# A tissue stiffness gradient patterns progenitor movements of the posterior body axis

**DOI:** 10.64898/2026.12.18.774633

**Authors:** Ana R. Hernandez-Rodriguez, Kiara H.Y. Kok, Joana M. N. Vidigueira, Alexander Winkel, Zekun Wu, Yisha Lan, Olivia C. Wells, Ameera Cunningham, Lucas Bray, Adam J. Reid, Leqian Yu, Kristian Franze, Fengzhu Xiong

## Abstract

Ordered cell allocation builds the embryonic body plan. During vertebrate axis elongation, mesenchymal cells of the posterior progenitor domain (PD) show graded lateral displacements along the anterior-posterior axis to enter distinct tissues. How this cell movement pattern is robustly sustained remains unknown. Here, using precision mechanical tools, we identify an anterior-posterior tissue stiffness gradient that encodes cell trajectories in the chicken PD. Under the push of elongating axial tissues, stiffer anterior PD regions deform moderately and transmit the push to softer posterior regions, causing posterior progenitors to move more laterally. The PD expresses a graded, disorganized extracellular matrix that depends on matrix metalloproteinase activity, which maintains the stiffness gradient. Attenuating stress transmission causes loss of graded lateral movement and progenitor accumulation in the PD, reducing paraxial mesoderm size and disrupting body axis proportion. Together, our findings establish that tissue mechanic patterning allocates specified cells to their destinations through passive deformations.

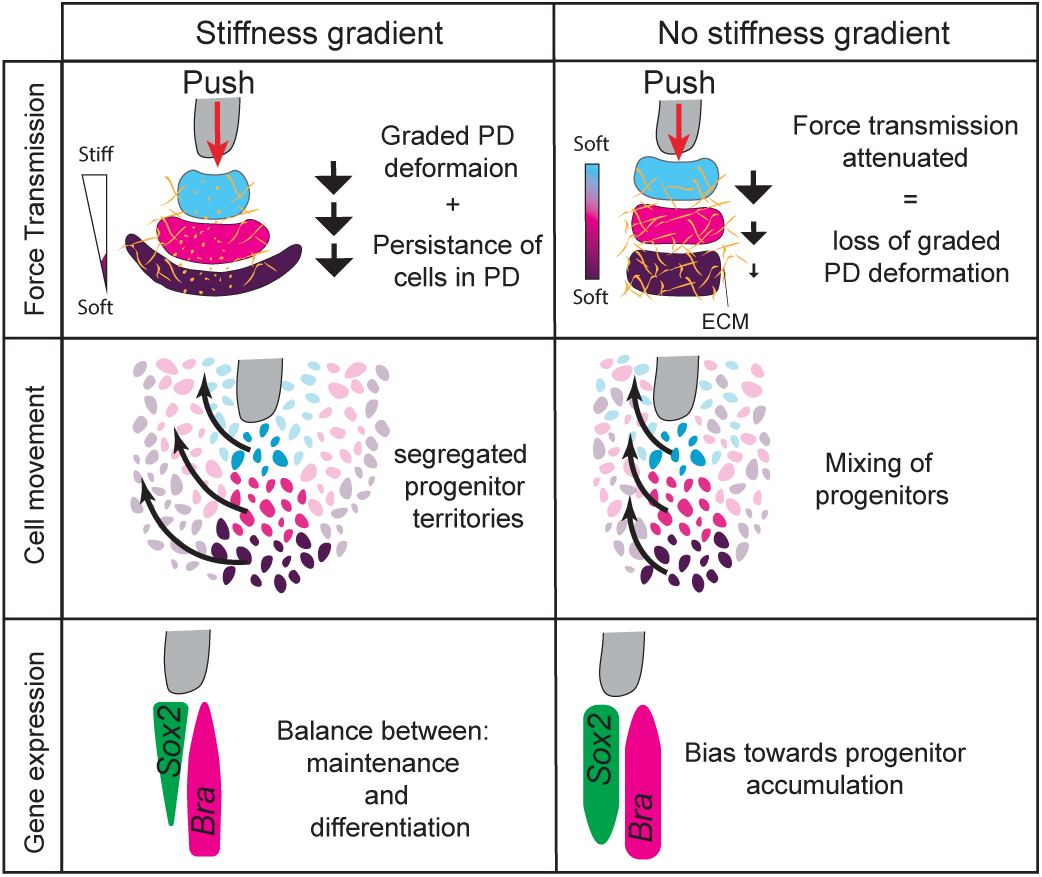

## INTRODUCTION

Development is a continued process of organized cell state and location changes. Stereotypic patterns of cell movements transform territories of specified cells (i.e., fate maps) into distinct tissues. In many cases, extensive tissue remodelling requires the progenitor cells to transition into a detached, motile state during their journey. The resulting mesenchymal tissues operate in a distinct mechanical regime, unable to productively sum up forces from individual cells^1^. Unlike their epithelial counterparts, which use patterned contractility^2–4^ and tension propagation^5–8^ to coordinate movements, mesenchymal cells rely more heavily on environmental guidance, such as chemotaxis^9^ and durotaxis^10^. These mechanisms have been extensively characterized in sheet- and stream-like cell migrations over substrates, such as the neural crest cells^10–12^. However, in bulk (3D) mesenchymal tissues, cells undergo extensive mixing and lack stable access to patterned substrates^13^. How these mesenchymal cells achieve robust, long-term trajectories to their target tissues remains unclear.

The posterior progenitor domain (PD) of vertebrate embryos is a prominent model for cell movements in a mesenchymal tissue. Situated posterior to the end of the axial tissues including the notochord and the neural tube (NT), the PD is a heterogeneous population containing differently-fated progenitors derived from epiblast cells that go through epithelial-mesenchymal transition following gastrulation^14–17^. The anterior-most territories of the PD harbour bipotent neuro-mesodermal progenitors (NMPs)^14,18^. Posterior to the NMPs, medial and lateral PSM progenitors and lateral plate mesoderm progenitors are arranged along an AP sequence that maps to their later medio-lateral (ML) order^14,19–21^. These progenitor territories are established and maintained by morphogen gradients of fibroblast growth factor (FGF), Wnt and Retinoic acid (RA)^22^, through a feedback gene regulatory network to balance the proportions of different cell fates^23^, and take a bulk morphology during posterior body formation^24,25^. As the axis elongates, specified progenitors leave the PD following characteristic bilateral trajectories corresponding to their fates (Figure 1A). The posterior-most progenitors exhibit the highest lateral displacement, whereas cells in the NMP territory show the least^14,21^. Many NMPs stay in the PD over long durations to supply the formation of the posterior-most parts (e.g. the tail) of the body axis^26–28^. This spatial-temporal pattern of cell movement is thus essential for the proper formation of the embryonic body plan.

**Figure 1.**
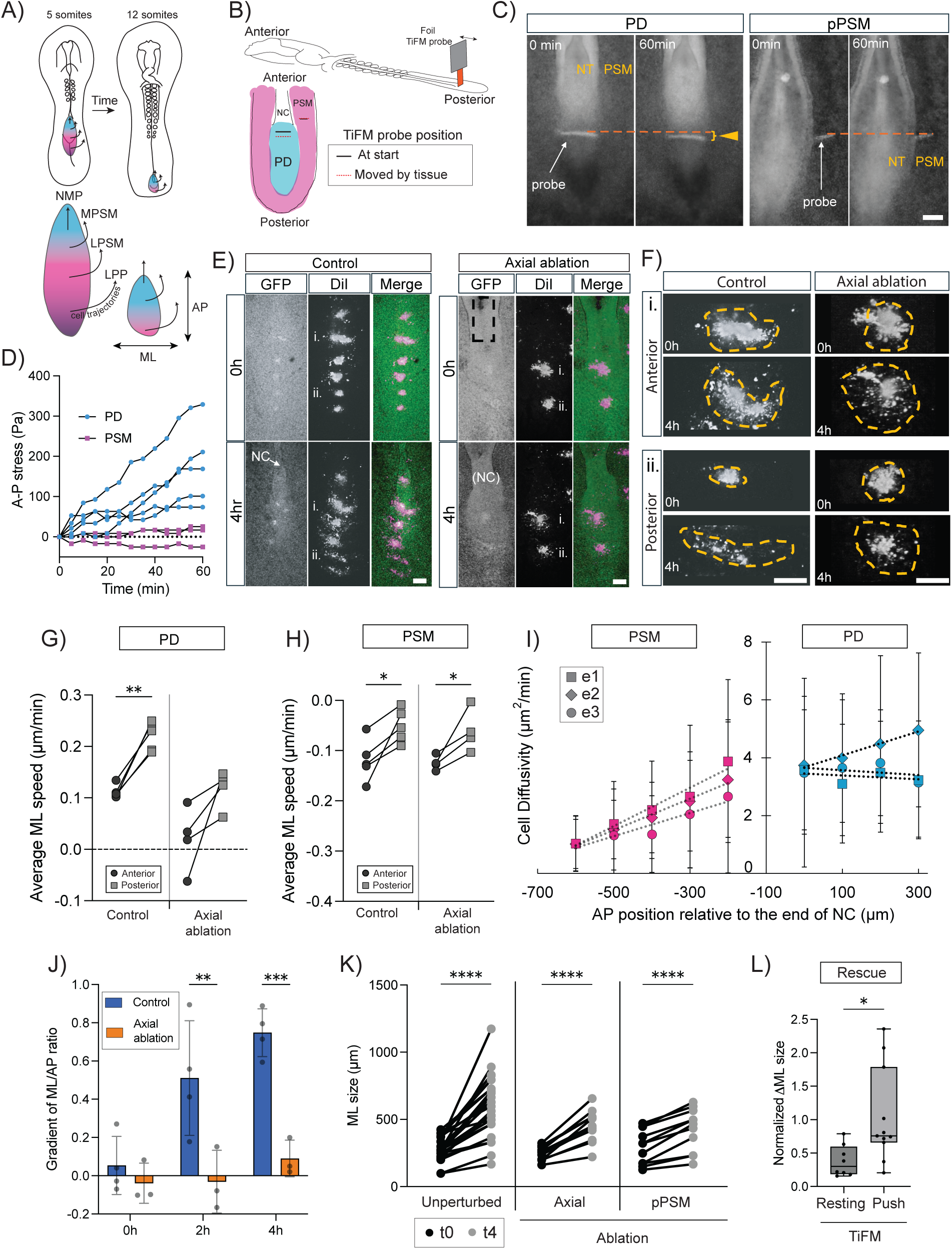
PD deformation and cell movements under axial stresses. **A.** Schematic of PD (progenitor domain) dynamics in avian embryos. Arrows show graded medial-lateral (ML) cell movement along the AP axis into distinct tissues: NMP (neuromesodermal progenitors, blue), MPSM (medial presomitic mesoderm, light magenta), LPSM (lateral presomitic mesoderm, dark magenta) and LPP (lateral plate progenitors, purple). Anterior territories persist to later stages. **B.** Schematic of TiFM force measurements by vertical insertion of cantilever-attached foils. NC: notochord; PSM: presomitic mesoderm (PSM). Arrow indicates direction of probe movement. **C.** AP stress measurement. Tailored aluminium foil probes (100-200µm wide, arrows) connected to a cantilever were inserted into GFP+ embryos. Deflections of the probe (marked by the dashed line, bracket and arrowhead) were recorded over time. NT: neural tube; pPSM: posterior presomitic mesoderm. Scale bar: 100µm. **D.** AP stress dynamics. Consistent with previous observations^41^, axial stresses rise after probe insertion towards a stalling stress (N=5/5). As a control, AP directed stress is not detected inside the pPSM (N=3/3). **E.** Lateral spread of DiI labelled cells in the PD along the AP axis. **i** and **ii** labels mark zoomed-in regions of the PD, ∼300µm apart. Black dashed line box shows the surgery site of pNC ablation. (NC) shows the location of missing NC tissue. Arrow indicates the advancing NC. Scale bars: 100µm. **F.** Zoomed in locations of E **i** and **ii**. Dashed lines delineate the shape of the labelled territories. Scale bar: 100µm. **G,H**. Average medio-to-lateral speeds of cells, from single cell tracks (see Figure S1D) of different PD and PSM regions (N=5 control embryos, N=4 axial ablated). Each region contains n=15-30 tracked cells contributing >200 speed measurements at 5 min imaging intervals. Cell speeds are not counted once the tracked cell leaves the defined region: aPD: 0-100µm posterior from pNC end; mPD: 200-300µm; pPSM: 200-300µm anterior from pNC end; aPSM 600-700µm. In G, control PD **p=0.0012, axial ablated PD n.s. p=0.0894. In H, control PSM *p=0.0235, axial ablated PSM *p=0.0483. Paired 2-tail t-tests. **I**. Cell diffusivity was modelled by fitting the mean square displacements (MSD) with a drift + diffusion model^29^ to separate the tissue deformation component. Data plotted are average (markers) ± S.D. (Standard deviation, error bars). Dashed lines show a linear fit separately for the PSM and PD regions. N=3 embryos, n=20-150 tracks per AP location per embryo. **J.** Linear fit of the aspect ratio (ML/AP) of 3-4 DiI labelled clusters along the AP axis for N=4 controls and N=3 axial ablated embryos. See also Figure S1A-B. 2-way ANOVA-Šídák’s multiple comparison test. n.s. p=0.8814, **p=0.0037, ***p=0.0007. **K.** ML width of DiI labelled clusters (t0, 0hr; t4, 4hr). N=25,11,12 respectively. ML widths increase in all groups (paired two-tailed t-tests, ****p<0.0001). **L.** Change in ML size between 0 and 4hrs normalized to original size, upon rescue of axial ablation with cantilever push. Unpaired two-tailed t-test *p=0.0122 (N=8 cantilever resting, N=11 cantilever pushing).

The relationship between cell motility and tissue deformation was explored to understand the ordered progenitor trajectories from the PD. In avian embryos, cell movements respond to FGF gradients and their neighbouring tissue environments^9^, raising the possibility of chemotaxis. However, local cell movements are found as non-directional and motility changes under FGF activity can also explain the cells’ longer-term directional bias^13,28–30^. An intriguing observation is that cells appear to move randomly on top of a stably moving extracellular matrix (ECM) network^13,31^, raising the possibility of tissue-level deformation carrying cells to their destinations. Importantly, passive tissue deformation can be driven non-locally, such as by forces from neighbouring tissues, and does not need to rely on active navigation by cells^31^. Instead, cells modulate their local ECM and tissue deformation according to their fate/destination. This model not only resolves the challenges faced by guidance mechanisms in bulk mesenchymal tissues, but also reconciles with the observations where altering cell fates in the PD affects their movement timing and trajectories^28,32–34^. How specified cells control their local tissue deformation remains unknown.

Tissue mechanical properties may provide an answer to this question. The mesenchymal PD cells show dynamic and variable shapes^35^, loss of basal lamina^17^, and increased motility and mixing^13,36^, which imply tissue-level fluidization^37–40^ that would make the PD susceptible to deformation by external forces. Recently, an anterior to posterior pushing force by the axial tissues (notochord and NT) on the PD was identified and found to promote the cell flow exiting the PD^29,41^, providing a candidate PD-extrinsic stress that could pattern cell movement trajectories by differentially deforming the progenitor territories along the AP axis. Directly probing the interactions between this axial stress and the PD’s material properties poses formidable technical challenges, as small-sized embryonic tissues like the PD require sensitive, high-resolution, minimally-disruptive, *in vivo* and *in situ* mechanical tools^42^.

Here we deploy atomic force microscopy (AFM)^10^ and tissue force microscopy (TiFM)^41,43^ to measure and test the role of tissue mechanics in the PD of chicken embryos. Strikingly, we discovered an AP tissue stiffness gradient specifically in the PD that enables the transmission of axial stresses to the posterior progenitor territories. Spatial analysis of gene expression and immunohistochemistry identify graded ECM expression and inhibiting matrix metalloproteinases (MMPs) abolishes the stiffness gradient. MMP inhibited PDs show axial stress attenuation and reduction of lateral cell flow in their posterior territories. Progenitors that do exit the PD become mixed and fail to form separate streams. Subsequently, PD size increases with an increase of *Sox2+* and *Brachyury (Bra)*+ NMP cells, while paraxial mesoderm becomes smaller and the overall body axis show altered elongation and proportion in a manner distinct from known signalling-mediated changes. Our results show that axial stresses are redistributed through ECM-mediated, graded tissue stiffness in the PD to drive deformation of different progenitor territories, enabling the progenitors to attain a correct amount of lateral movement appropriate for their fate and destination. Such pre-patterns of tissue mechanical properties may be a general mechanism for encoding cell allocation and tissue shape in mesenchymal morphogenesis.

## RESULTS

### Axial stress drives graded PD deformation and lateral cell flows

To begin to explore how PD deforms in a patterned manner under the recently-identified extrinsic axial push^29^, we first characterized the pushing force using TiFM^41,43^ in combination with microsurgeries and cell tracking in Hamburg-Hamilton (HH) stage^44^ 8-11 chicken embryos. By placing a blocking probe at the posterior end of the axis, we measured a clear AP-directed axial stress (reaching axial elongation stalling^41^ at 177±100Pa SD, Figure 1B-D) at the anterior border of the PD, whereas no such stress was found in the neighbouring presomitic mesoderm (PSM). We labelled different territories of the PD with DiI injections and tracked their deformation. The AP thinning and lateral extension of labelled territories occur in a graded manner along the AP axis (Figure 1E-F, S1A), as reported previously^31,45^. Correspondingly, the average medial-lateral (ML) cell speeds are low close to the notochord end (anterior) and are higher posteriorly (Figure 1G). Local cell motility, fitted to cell trajectories using a diffusion and drift model^29^, is similarly high across the PD in contrast to in the PSM where the motility shows a posterior to anterior gradient^13,29^ (Figure 1I). The removal of axial stress by posterior notochord, NT or PSM ablation, as reported previously^13,29^, drastically and quickly (<1hr) alters the tissue deformation patterns, reducing the lateral flow and abolishing graded differences (Figure 1E-G, J-K, S1B-C). As an internal control for trauma induced by tissue ablation, cell speeds in the PSM, which is lateral to the ablated tissues, remain unaffected (Figure 1H). The longer-term lateral trajectories of progenitors do not form in these embryos despite cells still exhibiting motility and spreading (Figure S1D). As a rescue control, re-introduction of an axial stress using cantilevers in the axial ablated embryos partially restores lateral deformations^29^ (Figure 1L). As a gain-of-function control, addition of extra axial stress to a total of 150-200% of the normal levels using TiFM in unablated embryos causes an increased speed of PD cell lateral movements (Figure S1E). These results confirm that axial stresses are required for the lateral flow of progenitors in the PD^29,41^, even for those in posterior territories far away (>400µm) from the end of notochord where the axial stress is imposed normally or experimentally. Importantly, the AP gradients of territory deformation and lateral cell placements also depend on the axial push. To explore potential transcriptional responses of the PD tissue to the axial stress, we examined gene expression using bulk RNAseq of the PDs of axis-ablated embryos, and found no strong differences compared to the control in the timescale when cell movement changes were already apparent (2hrs, Figure S1E-G), suggesting that axial stresses affect PD deformation through a tissue-level mechanical process without a cellular signalling response. Together, our results show that the PD passively yields under the extrinsic axial stress, and its deformation pattern underlies graded lateral cell movements.

### A stiffness gradient in the PD corresponds to stress-driven cell movement pattern

To understand the tissue mechanical properties of the PD which determine how it deforms under the axial stresses, we performed systematic AFM mapping of the PD and its surrounding body axis tissues from both dorsal and ventral sides (Figure 2A-C, S2A). Beads of ∼37µm in diameter were attached to the AFM cantilevers and forces of 5nN were applied, resulting in indentation through the superficial endoderm (for ventral measurements) and probing of intercellular/tissue properties, while maintaining sufficient planar spatial resolution (∼20µm) in the small PD tissue. Mapped embryos were subsequently fixed and stained for SOX2 and BRA, transcription factors that enable the identification and segmentation of notochord (strong BRA+), neural (strong SOX2+), PSM (diminishing BRA+) and NMP (SOX2+ and BRA+) regions^14^ together with morphological features (Figure 2B). Our measurements showed that, on average, the PD tissue was consistently ∼20% stiffer than the PSM, and both were significantly softer compared to the posterior NT and notochord (Figure 2C, S2A), consistent with their bulk mesenchymal tissue state. These relative differences were consistent with measurements using other larger-scale approaches such as pipette aspiration and indentation^46,47^, validating the AFM approach. Importantly, AFM provides unprecedented spatial resolution inside the PD, allowing us to detect a ventral AP gradient of decreasing tissue stiffness consistently present in embryos of variable stages and overall stiffnesses (Figure 2D-E, S2B-H), which did not exist in the PSM tissue immediately lateral to the PD. To complement the AFM measurements which do not reach the inner depths of the bulk PD tissue, we utilized TiFM to vertically insert cantilevers 70-100µm into the PD from the ventral side, in sequential locations along the AP axis (Figure 2F). As previously described^43^, at each location an oscillatory motion was induced and the tip position of the cantilever carefully tracked. The measured amplitude increased in a graded manner along the AP axis (Figure 2G-H), indicating a stronger resistance to the cantilever in the anterior PD, corroborating the AFM measurements and identifying a decreasing stiffness gradient in the PD. This gradient provides an immediate hypothesis that the graded lateral cell movement pattern (Figure 1A, E-F) is achieved by stiffer anterior territories (which deform less) transmitting the axial stress through the PD to the softer posterior territories, similar to pressing on a stack of playdough with different deformability (Figure 2I). This simple hypothesis not only explains the allocation of AP-arranged cells to specific ML positions (spatial), but also the midline persistence of the anterior-most (thus the stiffest) NMP domain throughout body axis formation (temporal).

**Figure 2.**
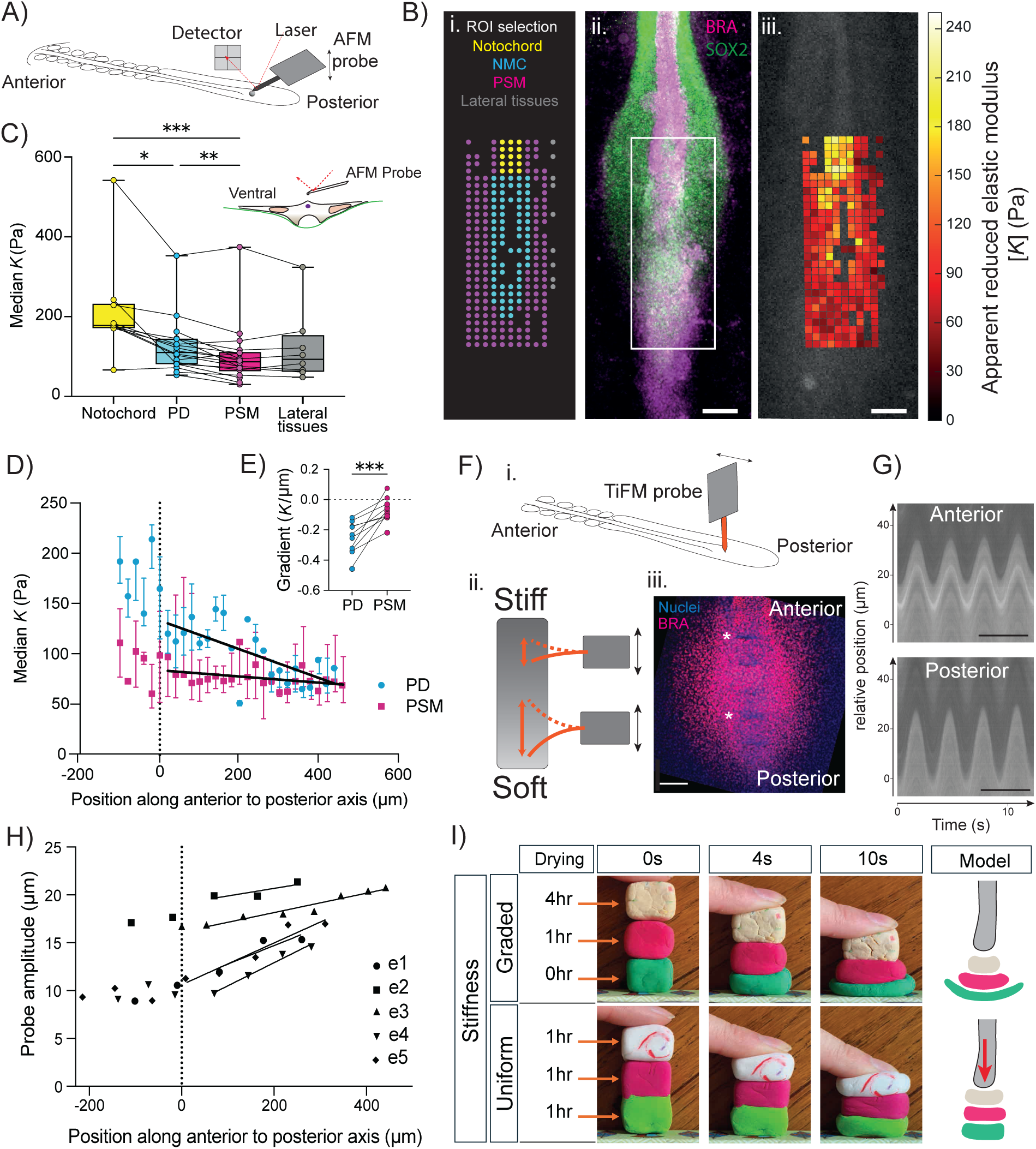
Mechanical measurements of the PD region show a decreasing stiffness gradient. **A.** Schematic of AFM measurements. Arrow: direction of probe movement. **B.** Example of an AFM measurement of the chicken PD, **i.** ROI identity of each AFM measurement. Assigned from **ii.** Brachyury (BRA) and SOX2 expression (immunofluorescence maximum intensity projection, white box: the AFM measurement region). **iii.** AFM measurement heatmap, overlaid over widefield image. Scale bars: 100µm. **C.** Ventral AFM measurement. Schematic shows the tissue-AFM configuration. Median apparent reduced elastic modulus (*K*) for different tissue regions (ROI) was plotted (lines pair measurements in the same embryo). Box and whiskers plot showing maximum, minimum, median and interquartile range. n=18 embryos. Holm-Sidak’s multiple comparison test. Notochord vs PD *p=0.0226, PD vs PSM **p= 0.00049, Notochord vs PSM ***p= 0.0008. Lateral tissues vs PD, PSM and Notochord all n.s. p>0.05. **D.** *K* comparison of PD (including some measurements of NC, position<0) and PSM on the same AP level in a representative sample (Median±SD). Position 0 on x axis corresponds to the end of notochord. Black lines: simple linear regression from 0. **E.** Gradients of linear regression calculated as in D. n=10 embryos, two-tailed paired t-test ***p=0.0008. **F.** TiFM mechanical assessment including **i.** schematic of vertical insertion. Arrows: AP probe movement. **ii.** equal imposed movement of probe holder result in large probe amplitude in softer tissues. **iii.** post TiFM measurement PD stained with Hoechst and BRA (maximum intensity projection) to accurately locate probe insertion sites (*). Scale bar: 100µm. **G.** Representative kymographs showing oscillatory probe amplitude. The sharp edge between dark and light indicates probe location. Scale bar: 20µm. **H.** TiFM probe amplitudes. End of notochord is 0. Black line shows simple linear regression from 0. Probe spring constant 0.03N/m. Oscillations at 0.5Hz, 10V. n=5. **I.** Playdough model of axial force transmission hypothesis. Playdough cubes dried for varying times were stacked to create a stiffness gradient and then compressed from above with a finger.

### Uniform cellular organisation and graded ECM expression in the PD

In search of an effective way to test our axial stress transmission hypothesis, we sought to identify the factors that regulate the stiffness of the PD tissue. In the PSM, a neighbouring mesenchymal tissue, it has been shown that tissue stiffness correlates with a cell density gradient and inversely correlates with a cell motility gradient^43,48^. However, in the PD, cell density did not vary significantly along the AP axis^35^ (Figure 3A). Cell shape, orientation distribution and F-actin intensity, often indicative of tissue properties in epithelial tissues^49^, were not graded in the mesenchymal PD (Figure 3B,I,N, S3A-D). Cell tracking analysis showed that cell motility in the PD was not graded along the AP axis, when separated from the tissue-level contribution to cell movement^31^ (Figure 1I). The expression of SOX2, which showed a noisy AP gradient in the PD (Figure 2Bi) on the tissue level^28^, did not correlate spatially with AFM tissue stiffness measurements (Figure 3C). To more broadly and systematically search for potential molecular regulators, we took advantage of recently published single cell transcriptome data of the posterior axis of chicken embryos^50^ and spatial transcriptome data of a human Carnegie Stage (CS) 9 embryo^25^ and performed cross-registration (Figure 3D). The chicken cells mapped faithfully to the human tissue locations, with correctly ordered body axis tissues (Figure S3E). We subsequently identified genes with graded expression along the spatial (AP) and fate (NMP towards PSM) axes of the PD in both human and chicken data (Figure S3F,G, S4, supplementary file 1-4). This analysis showed a prominent representation of ECM genes, such as fibronectin (FN1) and perlecan (HSPG2), which exhibited a gradient of expression that inversely correlates with the stiffness gradient (Figure 3E,F). To assess ECM protein expression and structure, we performed immunostaining and observed puncta-like (possibly globular form^13^) dispersion of FN1 and HSPG2 in the PD, with a notable increase in density towards the posterior (Figure 3G,H,J,L), this was in contrast to the neighbouring PSM where fibrous networks were found, forming a mesh like structure surrounding the tissue^51^. Versican (VCAN) and hyaluronic acid (HA) were more highly expressed in the PD in decreasing gradients along the AP axis (Figure 3H,I,K,M, S3D,H,I), correlating with the stiffness gradient. Notably, HA, known to act as a viscoelastic cushion and a lubricant^52^, was recently identified as a key contributor to PSM expansion in chicken embryos^48^. VCAN is a HA binding partner^53^ known to regulate the fibrous ECM network^54^. Overall, our results show that the PD has an actively regulated, complex ECM profile along the AP axis, in contrast to its uniform cellular organisation and properties, highlighting ECM as a likely candidate that underpins the tissue stiffness gradient.

**Figure 3.**
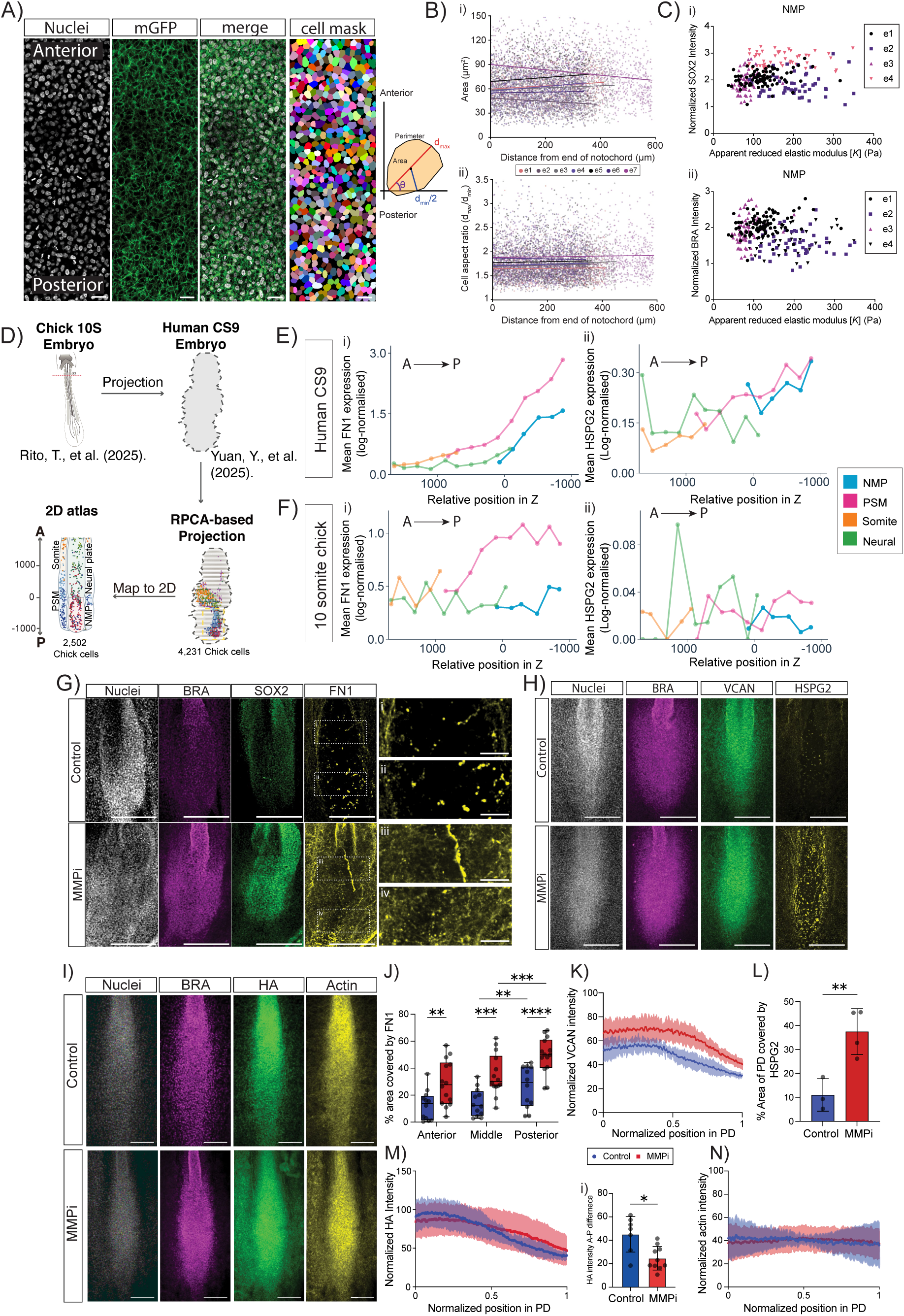
PD stiffness gradient correlates with AP differences in the ECM. **A.** Representative confocal slices of cell shapes in PD, using membrane GFP (mGFP) transgenic embryos stained with Hoechst. Diagram shows definitions of cell parameters: cell area, cell perimeter, long axis (d_max_), short axis (d_min_) and long axis orientation (angle θ). Scale bar: 20µm. **B.** Cell shape parameters of PD cells along AP axis, with 0 marking the end of the notochord. Lines: linear regression. n=7. **i.** Area of cells. AP gradient n.s. p=0.55. **ii.** Aspect ratio (d_max_/d_min_) of cells, AP gradient n.s. p=0.05. 2-tailed t-tests **C.** Correlation between *K* (AFM measurements) and normalized SOX2 (i) and Brachyury (BRA, ii) intensity levels. Fluorescence intensity integrated over 21µm from surface. n=4. **D.** Schematic of chick scRNAseq data projection to the spatial transcriptomic map of a human embryo. **E.** Average expression of fibronectin (FN1,**i**) and perlecan (HSPG2, **ii**) across posterior tissues in human. Z axis corresponds to the AP axis, with 0 marking the boundary between the NMP and neural regions of the 2D atlas. Each point shows the mean expression within a tissue-specific spatial bin. **F.** Average expression of fibronecting (FN1,**i**) and perlecan (HSPG2, **ii**) in chicken. **G-I.** Maximum intensity projection of confocal immunofluorescent images of HH10 PDs of DMSO controls and matrix metalloprotease inhibited (MMPi, GM6001) embryos. All stained for nuclei (Hoechst) and BRA. **G**, SOX2 and Fibronectin (FN1) staining. Scale bar: 200µm. Boxes: zoomed in locations of anterior and posterior PD territories, **i**, **iii** and **ii**, **iv** respectively, showing ECM organisation. Scale bar: 50µm. **H**, Versican (VCAN) and Perlecan (HSPG2) staining. Scale bar: 200µm. **I**. Hyaluronic acid (HA) and Actin (phalloidin). Scale bar: 100µm. **J.** Percentage of area of PD containing FN1, calculated from maximum intensity projections. Boxplot shows median, interquartile range, maximum and minimum values. PD subdivided into anterior, middle and posterior regions. n=12 control (blue), n=14 MMPi (red). Šídák’s multiple comparison test. Control vs MMPi: Anterior **p=0.0039, middle ***p=0.0003, posterior ****p<0.0001. Anterior vs middle: Control n.s. p=0.926, MMPi n.s. p=0.176. Middle vs posterior: Control **p=0.0046, MMPi ***p=0.0002. **K**. Versican (VCAN) intensity normalized to nuclear stain, along normalized AP axis in the PD. Dark lines: mean, shaded area: ±SD. n=3 control, n=4 MMPi. **L**. Percentage of PD area containing Perlecan (HSPG2). Bar chart: median±SD. n=3 control, n=4 MMPi; two-tailed Welch’s t-test **p=0.008. **M.** Hyaluronic acid intensity normalized to nuclear stain. Dark lines: mean, shaded area: ±SD. **i.** Normalized AP difference of intensity per embryo. Bar chart mean±SD. n=8 control, n=11 MMPi. Two-tailed Welch’s t-test *p=0.0118. **N.** Actin (Phalloidin) intensity normalized to nuclear stain. Dark lines: mean, shaded area: ±SD. n=8 control, n=11 MMPi.

### MMP activity underlies the ECM pattern and tissue stiffness gradient in the PD

To test the role of ECM in the observed tissue stiffness gradient, we treated embryos with a general matrix metalloproteinase (MMP) inhibitor (GM6001), as the PD is known to specifically express MMP15 and ADAMTS18^50,55^. MMP-inhibited PDs exhibited an increase of fibrous fibronectin structures in the PD and the disappearance of puncta (Figure 3G,J) as well as an increase in the levels of proteoglycans VCAN and HSPG2 and a loss of HA gradient (Figure 3H,I, K-M). Overall, the ECM organisation in the PD, under MMP inhibition, became more similar to that of the PSM. Strikingly, tissue stiffness across the PD was reduced to the level of the posterior PSM after MMP inhibition and the AP gradient was significantly reduced as measured by AFM (Figure 4A-D, S5A,B). Moreover, TiFM bulk measurements also detected a loss of AP gradient of probe amplitude, indicating uniform lower resistance to the oscillatory probe under MMP inhibition (Figure 4E,F, S5C). In parallel, we also applied a Wnt inhibitor (JW74) which supresses Wnt signalling in the PD known to drive NMP progenitors (SOX2+, BRA+) towards a PSM fate (BRA+)^23,24^. Interestingly, Wnt inhibited (WNTi) embryos also showed a reduction of the tissue stiffness gradient, suggesting a possible role of Wnt in instructing PD tissue mechanics. These data show that MMP-mediated ECM remodelling in the PD is required for the tissue stiffness gradient, offering an opportunity to test our axial stress transmission model (Figure 2I).

**Figure 4.**
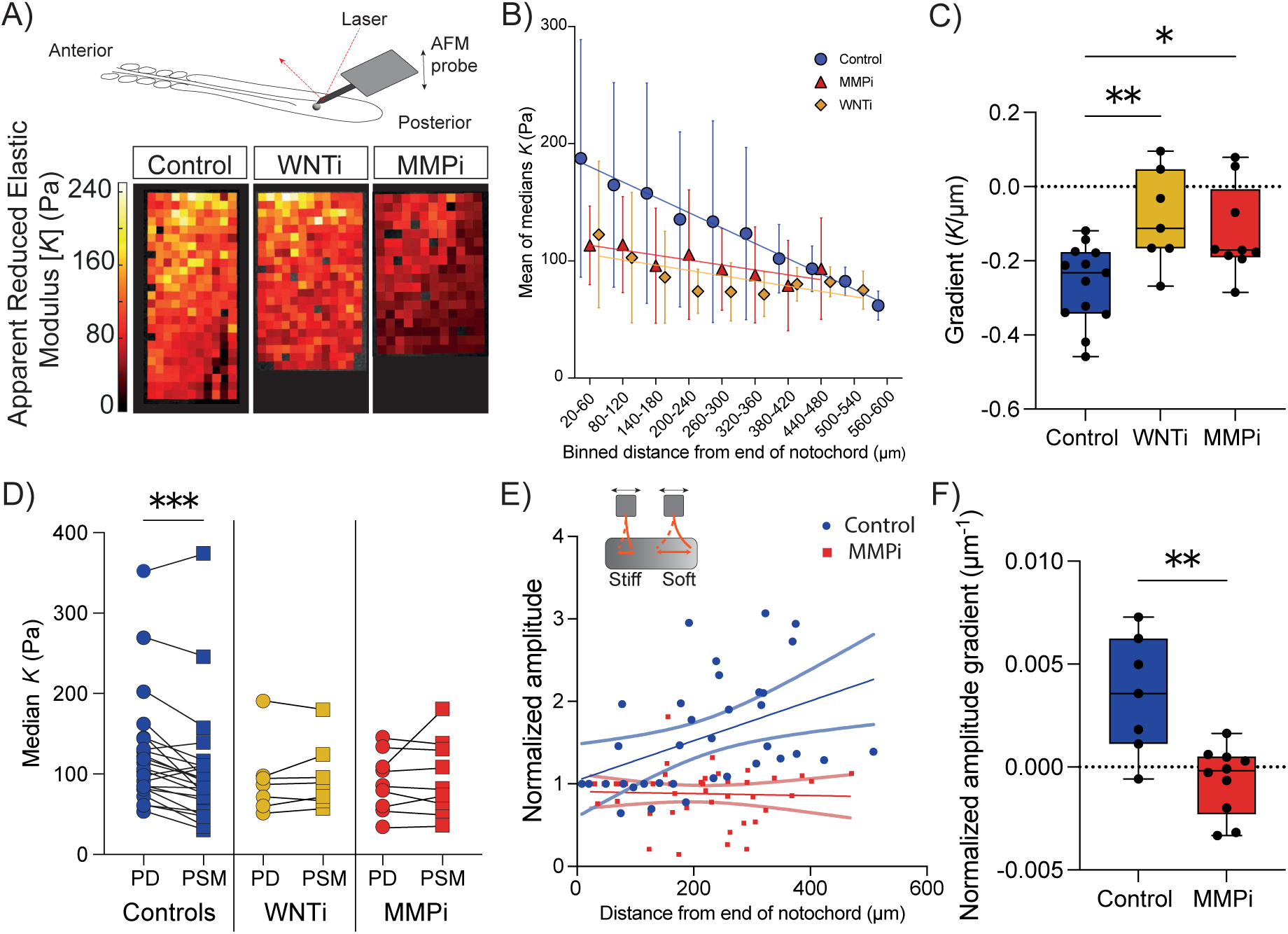
Matrix metalloprotease inhibition leads to loss of stiffness gradient in the PD. **A.** Above: Schematic of AFM measurements as in Figure 2. Below: representative heatmaps of AFM measurements. **B.** Mean of median *K* (±SD) along the AP axis in PDs. Solid lines: linear regression. Pooled controls (DMSO and Wild type, see also Figure S2B) n=13 embryos, WNTi n=6, MMPi n=9. **C.** Gradients of linear regressions. Boxplot shows median, interquartile range, maximum and minimum values. Dunnett’s multiple comparison Control vs WNTi **p=0.0066, Control vs MMPi *p=0.0215. **D.** Median *K* for paired PD and PSM. Paired two-tailed t-test, Control ***p=0.0004, WNTi n.s. p=0.364, MMPi n.s. p=0.480. **E.** TiFM amplitude measurements of control and MMPi embryos. Probe spring constant 0.03N/m. Oscillations at 0.1Hz, 20V. Amplitude normalized to the measurement closest to the end of notochord (0). Control n=7, MMPi n=10. Dark solid lines: linear regression, shaded lines: 95% confidence interval. **F.** Gradients of linear regression for normalised amplitudes. Boxplot shows median, interquartile range, minimum and maximum values. Unpaired two-tailed Welch’s t-test **p=0.0075.

### Loss of stiffness gradient attenuates axial stress transmission in the PD

Our hypothesis predicts that the pushing stress from the anterior axial tissues is transmitted across the PD through the stiffness gradient, resulting in differential deformation of progenitor territories. To test this in the embryo, we applied a double-cantilever configuration^43^ of the TiFM system. Here both cantilevers were inserted into the PD at equal depth aligned along the midline AP axis. The anterior cantilever functioned as the stress-sending probe to mimic the axial stress in a controlled manner. The posterior cantilever was the detecting probe, unloaded in the beginning of the experiment. We then drove the sending cantilever posteriorly creating a push on the PD, while monitoring the movement of the detecting cantilever (Figure 5A-B). In controls, the detecting cantilever moved posteriorly as the sending cantilever advanced, indicating detection of transmitted stress through the tissue. In MMP-inhibited embryos, the detecting cantilever moved less and the distance between the two probes at each driving step was smaller (Figure S5D). Furthermore, MMP-inhibited PDs showed pronounced tissue yielding including cases of micro-tearing behind the anterior cantilever and collision of the two cantilevers (Figure 5B, arrows, star). We quantified the apparent resistance of the sending probe movement at each voltage-controlled advancement step. Control PDs imposed higher resistance to the sending probe than MMP-inhibited PDs (Figure 5C-D), which in addition showed no difference between PD and PSM resistance, corroborating with AFM and TiFM characterization that PD becomes softened to the level of PSM under MMP inhibition. To quantify the transmitted force through the tissue we measured the detecting probe’s deflection compared with a no-resistance control. Despite similar levels of tissue compression, the transmitted force was significantly lower in MMP-inhibited PDs (Figure 5F,G), whilst there were no differences between resistance or transmitted forces in the control vs treated PSM (Figure S5E-G), evidencing that PD stiffness is specifically sensitive to MMP activities and PSM stiffness is not. These results show that without the stiffness gradient, the PD tissue does not effectively transmit the anterior axial stresses to its posterior territories. Instead, the anterior territories yield more locally. These mechanical changes likely will lead to altered progenitor territory deformations and a disruption of the graded lateral cell movement pattern throughout the PD.

**Figure 5.**
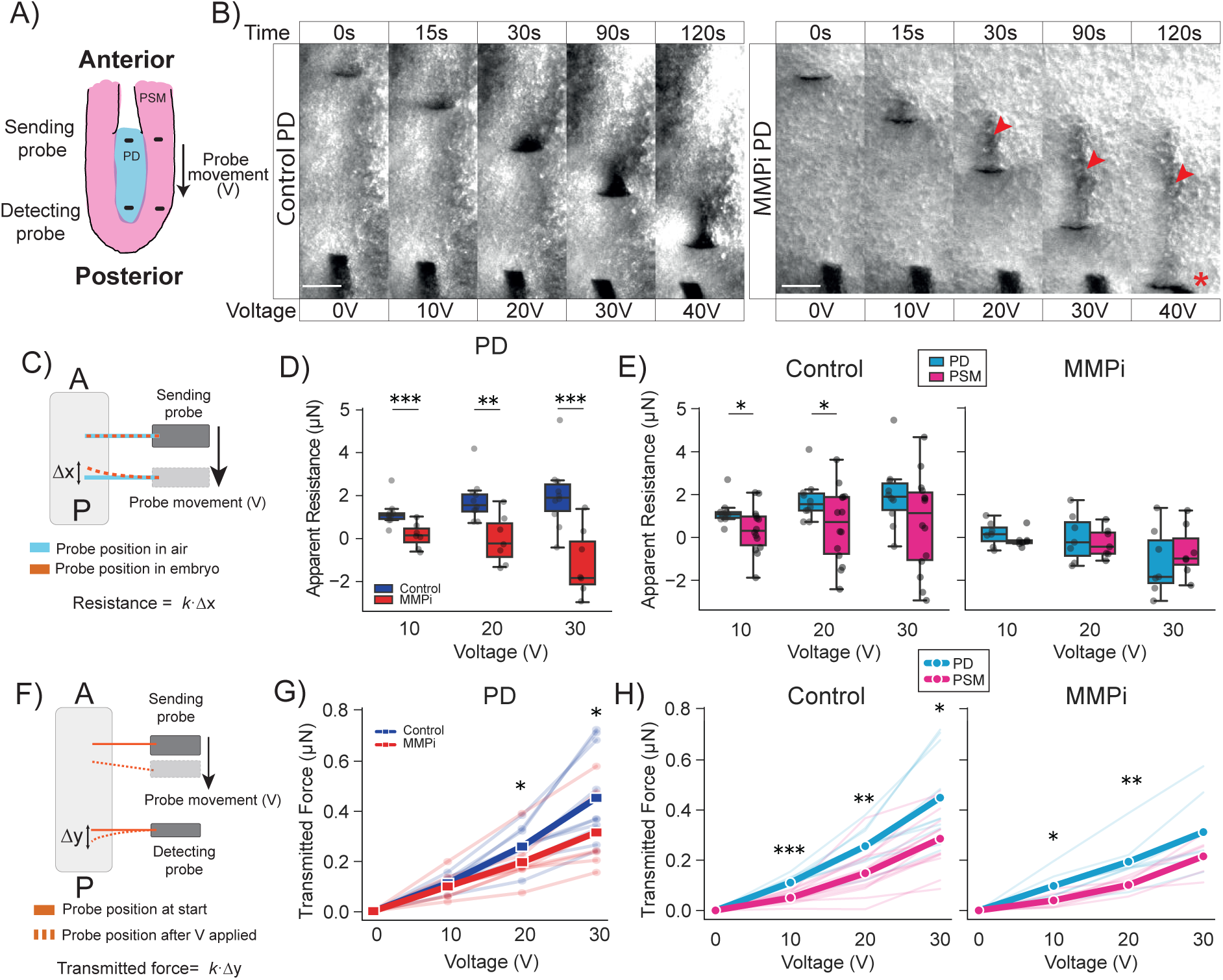
Stiffness gradient is required to transmit anterior stresses through the PD to posterior regions. **A.** Schematic of TiFM stress transmission experiment. Black lines mark probe insertion sites. Anterior (sending) probe is driven posteriorly (arrow) upon piezo voltage activation (V), and posterior (detecting) probe not driven. **B.** Example timeseries of probes driven by increasing piezo voltages in the PD of control and MMPi embryos. Red arrows: tissue micro-tears. Star: probe collision. Scale bar: 100µm. **C.** Schematic of apparent resistance measurement^43^. In the following experiments sending probe *k*=0.2N/m, detecting probe *k*=0.02N/m. **D.** Apparent resistance in PDs of control vs MMPi embryos. n=10 control and n=7 MMPi. One-tail Mann-Whitney U test: 10V ***p=0.0006, 20V **p=0.0034, 30V ***p=0.0006. **E.** Apparent resistance of PD vs PSM for control (n=10 PD and n=14 PSM) and MMPi embryos (n=7 PD and n=7 PSM). One-tail Mann-Whitney U test: control, 10V *p=0.0121, 20V *p=0.0421, 30V n.s. p=0.0938. MMPi, 10V n.s. p=0.1914, 20V n.s. p=0.4024, 30V n.s. p=0.7721. **F.** Schematic of transmitted force measurement. **G.** Transmitted force in PDs of control vs MMPi embryos. n=10 control and n=7 MMPi. One-tail Mann-Whitney U test: 10V n.s. p=0.0966, 20V *p=0.0439, 30V *p=0.0351. **H.** Transmitted force in PD vs PSM for control (n=10 PD and n=14 PSM) and MMPi embryos (n=7 PD and n=7 PSM). One-tail Mann-Whitney U test: control, 10V ***p=0.0001, 20V **p=0.0027, 30V *p=0.0104. MMPi, 10V *p=0.0131, 20V *p=0.0087, 30V n.s. p=0.1914.

### Disrupted PD deformation and cell movement pattern under MMP inhibition

To evaluate the effect of the stiffness gradient on tissue morphogenesis and cell movement patterns, we labelled PD territories with DiI and DiO spots and tracked their deformation. Upon the loss of the stiffness gradient (MMPi) labelled cell clusters failed to extend laterally in a graded manner along the AP axis as in the controls (Figure 6A-Ci), similar to the phenotype observed following axial ablation (Figure 1E-F) but with a notable distinction that the AP shortening of labelled territories remains similar to controls (Figure S6A), indicating presenting axial stress. This phenotype was also observed under a different MMP-inhibitor, Batimastat (Figure 6Cii). Notably, the labelled cells in the posterior territory not only moved less laterally, but also mixed on the paraxial side with cells from the anterior territory whereas in controls these cells formed separate streams (Figure 6B, arrows). To account for mosaic dye-labelling bringing potential positional variability and inaccuracies, we used a recently-established, fully-labelled transgenic “FuChi” line^56^ for live imaging (Movie S1,2). These embryos express H1.0-Fucci(CA)2 constructs of cell cycle markers^57^, that result in mosaic nuclear labelling of densely-packed PD cells, due to the heterogeneity of cell cycles (Figure 6D), allowing tracking of individual progenitors. After registering the movies to the reference frame of the end of the notochord, we tracked the cell movement patterns of the whole PD (Figure S7A). In MMP-inhibited PDs, cell speed was reduced and they showed a more directed anterior motion towards the notochord end (Figure 6E,F); in addition, the diffusion exponent (*α*) and diffusion coefficient (*D*) were calculated to characterize migration. Control progenitors showed Brownian motion (*α* ∼ 1) as expected^13^ whilst MMP inhibited embryos exhibited closer to super-diffusive motion (*α* ∼ 1.4), most prominently in the posterior PD (Figure 6G,H), consistent with their more directional, unresisted relative movements towards the notochord end as the latter advances (Figure 6F). Tracked cells in the PSM showed a similar phenotype (Figure S7B-E). These results show that with the weakening/yielding of the anterior PD as a result of ECM change, the axial forces from the advancing notochord are no longer acting on the posterior PD, resulting in its relative anterior, rather than lateral, movement and subsequent progenitor mixing (Figure 6B). Moreover, the fucci marker expression distribution (indicating cell proliferation) was indistinguishable between control and MMPi-treated PDs (Figure S6B,C). We also observed no differences in cell motility between hCDT1 (G1) and hGMNN (S/G2) cells (Figure S7F). These results corroborate previous findings that cell proliferation does not majorly affect progenitor flow^13^, and show that the MMPi cell movement phenotype is not due to a change of cell division. The overall cell movements in different tissues and their relative differences were similar between control and MMPi embryos, suggesting no gross cell motility defects caused by the drug (Figure S7G,H). To control for the effect of MMP inhibition on neighbouring tissues of the PD, we performed transplantation of treated PDs to an untreated host (Figure 6I,J). Strikingly, the MMP-inhibited transplant deformed closely around the advancing axial tissues indicating reduced stiffness, contributed significantly less to the PSM, and exhibited a less graded deformation over time (Figure 6K, S6D-F), phenotypes fully consistent with PDs in MMP-inhibited whole embryos. Together, these results show that the loss of the tissue stiffness gradient in the PD by MMP-inhibition disrupts the differential lateral displacement of cells in the PD, implying direct impacts on the correct formation of the body axis.

**Figure 6.**
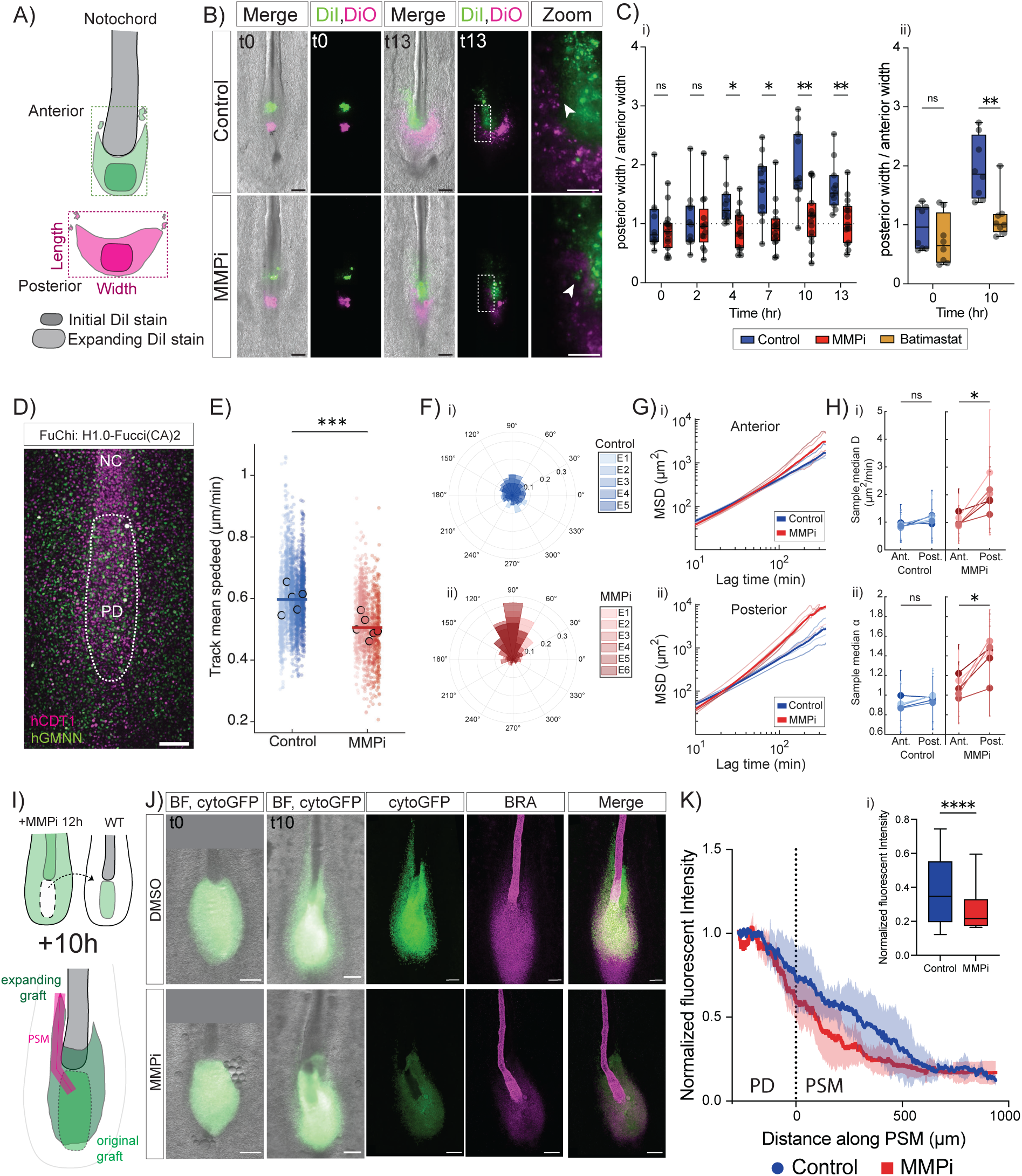
Loss of stiffness gradient disrupts progenitor lateral movements. **A.** Schematic of DiI and DiO labelling and tracking in the PD. **B.** Example of labelled embryos at 0hr (t0) and 13hr (t13) after injection. Scale bar:100µm. White dotted box show zoomed-in regions (scale bar: 50µm). Arrows indicate separated cell streams (control) or cell mixing (MMPi). **C.** Width ratio between posterior vs anterior labelled clusters over time. **i.** Control vs MMPi (GM6001). Šídák’s multiple comparison test, n=11 control, 15 MMPi, 0hr n.s. p=0.987, 2hr n.s. p=0.999, 4hr *p=0.0224, 7hr *p=0.016, 10hr **p=0.0096, 13hr **p=0.0085. **ii.** Control vs Batimastat MMP inhibitor. Šídák’s multiple comparison test, n=8 control, 8 Batimastat, 0hr n.s. p=0.520, 10hr ** p=0.0011. **D.** Example confocal image of a transgenic FuChi^56^ embryo. Dotted line delineates PD. Scale bar: 100µm. **E-H.** Cell tracking results. Nested analysis, with N=5 control and N=6 MMPi movies; n=501,353,580,490 and 580 control tracks and 179,360,186,119,178 and 218 MMPi tracks, respectively. **E.** Cell speeds. Small dots: measurements from individual tracks; large solid dot: median of each embryo. Lines mark means of median track speeds. Mixed-effect ANOVA ***p=0.00015. **F.** Track direction, where 90° is towards anterior and 270° is towards posterior, relative to the NC. PD tracks in control (**i**) and MMPi (**ii**). **G.** Mean squared displacement (MSD) in Anterior PD (**i**) and Posterior PD (**ii**). Translucent lines are mean MSD of tracks in each embryo. Solid line is the mean of mean MSD of tracks. **H.** Paired median diffusion coefficient, *D* (**i**) and median anomalous diffusion exponent, *α* (**ii**) calculated from each individual track, error bars: ±SD. Wilcoxon matched-pairs test, for **i**. Control n.s. p=0.125, MMPi *p=0.0312; for **ii.** Control n.s. p=0.125, MMPi *p=0.0312. **I.** Schematic of transplantation and analysis of control or treated PD into a non-treated embryo. **J.** Brightfield (BF) and immunofluorescence (BRA) confocal maximum intensity projection. Scale bars: 100µm. **K.** Fluorescent intensity along presomitic mesoderm (PSM), normalized to maximum intensity inside the transplanted PD. 0 marks the end of notochord. Dark lines: mean, shaded area: ±SD. n=4 control, n=5 MMPi. **i.** Boxplot showing median, interquartile range, maximum and minimum values. Two-tailed Welch’s t-test ****p<0.0001.

### Progenitor fate imbalance and body formation defects following disrupted cell movement patterns

To assess the developmental consequences due to the disrupted cell movement patterns, we stained for the fate markers *Sox2* and *Bra* using hybridized chain reaction (HCR) at different time points following MMP inhibition. In the longer-term, *Sox2* and *Bra* signals were markedly increased in MMP-inhibited PDs (Figure 7A, Bi, S8A,B). Cell density increase was not apparent under drug treatments (Figure 7C), however, when assessing PD morphology we observed a significant increase in PD thickness (Figure S8C). These results corroborated the tracking, labelling and transplant experiments, which suggest that disruption of lateral cell movements leads to progenitor accumulation in the PD. Importantly, Wnt inhibition led to an overall increase in *Sox2* expression, but no strong changes in *Bra* (Figure 7Bii), indicating expected signalling-driven progenitor fate changes towards neural^24^. This expression pattern was distinct from the MMPi phenotype, although both WNTi and MMPi affected the tissue stiffness gradient (Figure 4B-C). Reduced lateral flow of progenitors in PD into the PSM was expected to impact body axis formation as PSM is a key driver of elongation^13,29^. Indeed, MMP-inhibited embryos showed a shorter body over time as compared to controls (Figure 7D,E, S8D,E). As Wnt and FGF inhibitions also reduce elongation (interpreted as fate change^24^ and motility reduction^13^, respectively), we examined somite formation patterns to further compare these conditions. MMP-inhibited embryos showed more anterior, evenly smaller somites (Figure 7F, S8G). These somites follow a growth rate identical to the controls (Figure S8F) suggesting the size reduction was not primarily due to a defect in proliferation but an initially smaller PSM, consistent with the transplant experiments that produced narrowed PSMs from treated PDs (Figure S6D-F). Distinctly and as expected, FGF inhibition generated a peak of large somites before later somites diminished (Figure 7F), due to the movement of the determination front posteriorly^58^ and the reduction of motility^13^, respectively. Wnt inhibition on the other hand showed prominent reduction of later somite sizes (Figure 7F), which can be partly explained by the gradual depletion of PSM progenitors through fate change in the PD^32^. Taken together, these results show that ECM-perturbed embryos develop body axis disproportion including an increase of PD and a reduction of PSM/somites, without prominent cell state changes such as somite patterning and neural bias associated with classical signalling defects, consistent with a specific lateral cell movement defect following the loss of the tissue stiffness gradient.

**Figure 7.**
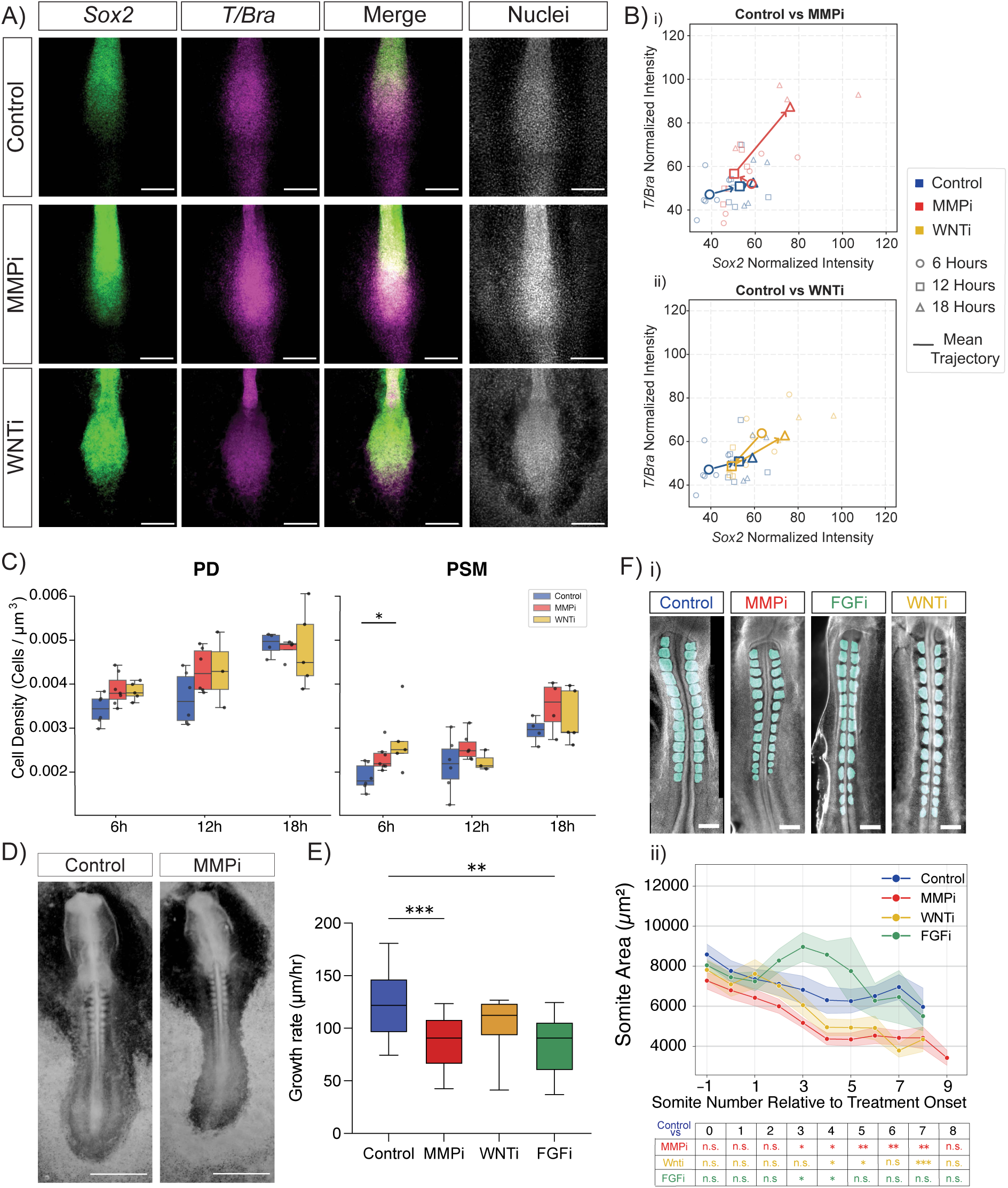
MMP inhibition causes progenitor persistence in the PD resulting in shortened body axis and reduced somite size. **A.** Representative maximum intensity projection of HCR-FISH for *Sox2* and *T-Bra*, treated for 12hr. Scale bar: 100µm. **B.** normalized *Sox2* and *T/Bra* intensities. Small marks: medoid per embryo normalised to cell density; large marks: mean of medoids. Treatment course: 6hr (circles), 12hr (squares) and 18hr (triangles), arrows show trajectory over time. For 6hr, 12hr and 18hr control n=6,6,4; MMPi n=5,6,4; WNTi n=5,3,4 respectively. **C.** Cell density measured from embryos in B. Two-tailed Mann-Whitney U test, n.s. (p>0.05) for most pair comparisons. *p=0.0173 (PSM, control vs WNTi). **D.** Brightfield example image of control and MMPi embryos after 12hrs of treatment. Scale bar: 1mm. **E.** Body axis growth rates. Boxplot showing median, interquartile range, maximum and minimum values. Length of embryo measured from 3^rd^ somite to tailbud. n=21 control, n=26 MMPi, n=8 WNTi, n=9 FGFi. Ordinary one-way ANOVA, control vs MMPi ***p=0.0002, control vs WNTi n.s. p=0.359, control vs FGFi **p=0.0048, MMPi vs WNTi n.s. p=0.380, MMPi vs FGFi n.s. p=0.998, WNTi vs FGFi n.s. p=0.469. **F. i.** Example of extended depth of focus projected widefield image of Hoechst stains (nuclei) used to measure the size of somites. In cyan, somite masks. Scale bar: 500µm. **ii.** Somite area by somite number at treatment onset, where 1 is the 1^st^ somite formed after treatment started. Embryos with 7+ somites before treatment were used. Shaded area: ±s.e.m. n=9 control, n=9 MMPi, n=3 FGFi inhibited, n=4 WNTi. Control vs MMPi: one-tailed Welch’s test (H_1_: Control>MMPi). At somite: 0 n.s. p=0.163, 1 n.s. p=0.155, 2 n.s. p=0.119, 3 *p=0.035, 4 *p=0.014, 5 **p=0.009, 6 **p=0.005, 7 **p=0.002, 8 n.s. p=0.192. Control vs WNTi: one-tailed Welch’s test (H_1_: Control>WNTi). At somite: 0 n.s. p=0.410, 1 n.s. p=0.767, 2 n.s. p=0.909, 3 n.s. p=0.382, 4 *p=0.099, 5 *p=0.078, 6 n.s p=0.056, 7 ***p=0.0005, 8 n.s. p=0.186. Control vs FGFi: two-tailed Welch’s t-test. At somite: 0 n.s. p=0.575, 1 n.s. p=0.875, 2 n.s. p=0.179, 3 *p=0.049, 4 *p=0.029, 5 n.s. p=0.431, 6 n.s. p=0.820, 7 n.s. p=0.750, 8 n.s. p=0.717.

## DISCUSSION

### Tissue mechanics as the effector linking cell fate and cell movement in the PD

Our work establishes that tissue mechanics execute the fate map of cells patterned by signalling pathways and transcription factors^9,28,32,33^, which in this context ensures the proportional contribution of mesenchymal progenitors to target tissues that form the body plan (Graphic abstract). For the PD, the relationship between a cell’s early location along the AP axis and its fate and eventual ML position is well established by classical fate-mapping and grafting studies^33,59,60^. Our model challenges the prevailing assumption that cells must actively migrate to their tissue destinations. While mesenchymal cells are individually migratory and PD cells have been shown to spread on ECM-coated surfaces in a motility-dependent manner^34^, and migrating mesenchymal cells can locally interact to help each other^61^, the stereotypic, highly-patterned trajectories are unlikely to be emergent properties achievable without environmental constraints and drivers^12,2612,26^. Our work here shows that cells do not need to know their trajectories intrinsically or follow guidance cues but can rely on controlling their local tissue stiffness to be allocated passively by an extrinsic force driving differential deformation. A number of phenomena are easily explained with this idea. For example, stiffer regions of the PD, such as the anterior NMP domain, not only transmits axial stress to more posterior domains, but also become more persistent on the midline as a result of its small lateral deformation. This explains the essential long-term maintenance of the NMP population in the caudal signalling environment which sustains body axis elongation over an extended period of time through tail formation^14,62^. Similarly, the coherent average movement between cells and the ECM^31^ is challenging to explain under chemotaxis or durotaxis models, but is predicted here as tissue-level deformation carrying randomly moving cells.

### Molecular and cellular mechanisms of tissue rheological regulation in the PD

Our gene expression, ECM pattern and signalling inhibition analysis raise a scenario of tissue mechanical property regulation in the PD. Signalling gradients (e.g., Wnt) controls AP graded expression of ECM components and/or MMPs, which interact in the extracellular space to create a structure of graded stiffness. The similarity of MMPi and WNTi in disrupting the stiffness gradient supports this, while WNTi additionally cause prominent fate changes in the PD, suggesting that MMP expression/activity may be one specific branch that regulates tissue mechanics downstream of Wnt signalling and/or cell fate specification. Interestingly, direct activation of ADAMTS18, the PD-specific MMP^50^, by canonical Wnt signalling has been found in the myoepithelial cells of the developing mammary gland^63^.

How ECM pattern and structure determine mechanical properties of bulk mesenchymal tissues such as the PD remains an open question, with likely considerable complexity involving a number of ECM components as our investigation starts to reveal here. For example, proteoglycans like versican can bind to collagen matrices and reduce its elastic modulus^54^. The counter-intuitive softening of the PD with increased fibronectin fibrils may be due to their facilitation of cell movement^34^, whereas the fibronectin-clear anterior PD region may enable stronger, longer-lasting cell-cell junctions leading to less deformable tissues. An interesting distinction between the PD and the PSM, another model bulk mesenchymal tissue, is that the PD does not appear to utilize gradients of cell density or motility for mechanical regulation^35,43,48,64^. One possibility is that the PD is a much smaller tissue compared to the PSM and cell motility is high enough to disrupt cellular organisation patterns at the smaller length scale. An ECM gradient, on the other hand, can be more robust as the expression, secretion and modification with secreted enzymes like MMPs can be “averaged” in the extracellular space to create tissue scale gradients that overcome the heterogeneity^28^ in cell specification and cell movement. Consistent with this idea, ECM has been found to be much less motile (and pattern preserving) as compared to cells in the PD^13^. This makes ECM modulation a preferred strategy in highly dynamic mesenchymal tissues. Indeed, despite the technical and embryo-to-embryo variabilities we encounter in PD mechanical measurements (see “limitations of the study”), one striking observation was the smooth, graded increase of TiFM probe amplitude in the PD along the AP axis, showing that the mechanical gradient is a very precise feature on this small tissue scale, consistent with its task to deliver highly-ordered mesodermal progenitors. Future work will focus on linking the patterning signals and fate transcription factors to ECM and MMP control and analysing the structural features of the ECM to determine how they affect cell rearrangement, towards a cross-scale molecular-physical model of mesenchymal tissue stiffness. Given the challenges of the small, dynamic PD tissue *in vivo*, these mechanisms may be more suitably studied using an *in vitro* model such as explanted or induced PD tissues in future.

### Extrinsic forces and mechanical prepatterns as a general mechanism for embryos

A fundamental question in developmental biology is how cell states encode tissue shape information. As active soft matter, tissues have different options across the spectrum from stress patterns to rheology patterns, and stress-rheology interactive regulation through cell mechanotransduction and mechanoresponse, to execute morphogenesis. Significant technological challenges remain in direct, high-resolution characterization of stress and rheology for small embryonic tissues *in vivo*, barring the elucidation and distinction of the physical mechanisms different tissues use. With the rapid advance of -omics molecular maps and cellular resolution live imaging, the lack of comparable mechanical tools presents a particularly limiting bottleneck for developmental biology. Further innovations on the precision and access for systems used here (AFM, TiFM) in combination with a variety of other approaches such as embedded sensors and imaging-based modelling are likely needed to create a comprehensive “mechanome”.

Still, with quantitative measurements and controlled mechanical perturbations performed by us and others, it’s now possible to start to define the strategies tissues must take within the bounds of their mechanical capacity and constraints. In mesenchymal or mesenchymal-like developing tissues, it may not be a feasible strategy to pattern active cellular forces or impose long-term mechanical signals, as the tissue yields on a short time- and length-scale. This limits the ability of the cells to sense or interpret tissue level mechanical information such as an extrinsic stress from neighbouring tissues^29^ or extraembryonic structures^6^. In these cases, the pattern of future tissue shape has to be coded in the mechanical properties. Such mechanisms will have a distinctive signature of taking effect before the onset of the extrinsic forces, i.e. mechanical pre-patterning^38^, because the room for feedback and adjustment after the onset of extrinsic forces is constrained. More generally, in the soft regime of early embryonic tissues where epithelial-mesenchymal transitions and ECM expression and remodelling dominate tissue rheology regulation in a narrow mechanical range (order of 100-1000 Pa), we expect extrinsically-driven, pre-patterned morphogenesis to be more widely-present than currently recognized.

### Limitations of the study

Chicken embryos were instrumental for the reported mechanical measurements and perturbations but were limited on targeted genetic perturbations. Commercially sourced eggs are not synchronized in development and are known to exhibit variations in embryo sizes and survivability, together with variabilities in *ex ovo* culture preparations leading to embryo-to-embryo variabilities in most experiments. The high-level of technical challenges in executing AFM and TiFM experiments limit the throughput and timescale, leaving longer-duration experiments such as viscosity assessment for future work with improved mechanical systems and culture conditions. AFM mapping is sensitive to local imperfections of the tissue surface such as debris or microdamage. TiFM measurement may vary from embryo to embryo as a consequence of insertion depth variation. Certain antibodies (e.g. Collagen) did not work well on the embryos limiting a more systematic assessment of ECM composition and architecture. General MMP inhibitors were used as no specific inhibitors of ADAMTS18 or MMP15 were available, and a CRISPR-electroporation knockout strategy did not achieve sufficient efficiency to reduce ADAMTS18 activity (data not shown).

## Acknowledgement

The authors thank Bertrand Benazeraf, Golnar Kolahgar, Ben Steventon, Julia Becker, Alessandro Mongera, Ashley Libby and members of the Xiong lab for reagents, technical assistance, and comments. This study is supported by a Wellcome Trust / Royal Society Sir Henry Dale Fellowship (215439/Z/19/Z), a UKRI-EPSRC Frontier Research Grant (EP/X023761/1, originally selected as an ERC Starting Grant) and a Wellcome Trust Career Development Award (325737/Z/25/Z) to F.X., an SBS-Gurdon Studentship to A.R.H., and an ERC Synergy Grant 101118729 UNFOLD, German Research Foundation (DFG) project 460333672 CRC1540 EBM, and an Alexander von Humboldt Professorship (Alexander von Humboldt Foundation) to K.F. Y.L. also acknowledges a Cambridge International Scholarship. L.B. also acknowledges an Amgen Scholarship. The authors declare no competing interest.

## Author Contributions

A.R.H., J.M.N.V. and F.X. conceptualized and designed the project. A.R.H., K.H.Y.K., J.M.N.V., and F.X. performed the experiments and analysed the data. A.R.H., A.W. and K.F. designed and performed the AFM experiments. Z.W. and L.Y. performed the analysis of human and chicken spatial gene expression with inputs from A.R.H. Y.L. contributed to cellular image analysis. A.R. contributed to RNAseq analysis. O.C.W., A.C. and L.B. contributed to experiments under the supervision of A.R.H.. A.R.H. and F.X. prepared the manuscript with input from all authors.

## METHODS

### Chicken embryo collection and culture

Wild type fertilized chicken eggs (MedEgg Inc), membrane GFP^65^, cytoplasmic GFP^66^ and FuChi^56^ transgenic eggs (National Avian Research Facility (NARF), University of Edinburgh) were stored in a fridge (14°C) for up to 2 weeks and incubated in a 38°C 60% humidity incubator (Brinsea). An animal protocol is not required for the embryonic stages studied in this work (under 2 weeks, or 2/3 of gestation time for chicken) following the UK Animals (Scientific Procedures) Act 1986. Embryos were staged using Hamburger and Hamilton (HH) staging series^44^ or by somite number as stated, following extraction from the egg using the EC culture protocol^67^. For drug treatments, MMP inhibitor GM6001 (Abcam, ab120845), Batimastat (Cambridge Biosciences, 331-10319-5), or Wnt inhibitor JW74 (Biotechne, 5653) at 100µM, or FGF inhibitor PD173074 (Cayman Chemical, 13032) at 4µM, was added to the agar albumin culture dishes. 1-5 somite stage embryos were incubated on drug-containing culture dishes for ∼12hr (unless otherwise stated) to allow sufficient time for the drugs to take effect. The embryo culture dishes were maintained in a humidified slide box in the incubator all time except when they were taken out briefly for examination and snapshot imaging.

### DiI, DiO labelling and imaging

DiI and DiO injections were performed by mouth pipetting with a sharp-tipped glass needle (2.5mg/ml stock solution in ethanol or DMSO diluted in Ringer’s solution immediately prior to needle loading). The needle enters from the ventral side targeting different AP locations of the PD and the pPSM. For cell tracking and dispersion measurements in Figure 1, S1, the embryos with injected DiI spots were incubated for ∼2hrs to allow some single cells to appear around the spots, before mechanical or surgical perturbations were performed. In Figure 6, the embryos were incubated over 13hrs and imaged every 2-3hrs. Embryos were incubated with the EC culture plates in a moisturized slide box inside the incubator. Snapshots were taken with a fluorescence stereomicroscope (MZ10F, Leica) overlaying the brightfield images with the fluorescence signals.

### Embryo fixation, immunostaining and hybrid chain reaction (HCR)

Embryos were fixed with 4% PFA overnight at 4°C. For immunohistochemistry, on an orbital shaker samples were permeabilized with 0.5% TritonX PBS, then blocked with 3% bovine serum albumin (BSA), 5% Donkey Serum (DS) and 0.1% TritonX. Primary and secondary antibodies were incubated over night at 4°C, in 0.25% TritonX, 0.25% Tween20, 0.5% BSA and 1.5% DS. Antibodies used: Sox2 (Millipore, ab5603, 1:500), Brachyury (R&D, AF2085, 1:200), Fibronectin ( DSHB, B3/D6, 1:50), Versican (Antibodies.com, A308869, 1:500), Perlecan (DSHB, 5C9, 1:50), Fibrillin (DSHB, JB3, 1:50); anti-goat (abcam, ab150132, 1:400), anti-rabbit (abcam, ab150073, ab150075, 1:400), anti-mouse (abcam, ab150109, ab150107, 1:400), phalloidin 488 (Fisher Scientific, A12379, 1:400). Hyaluronic acid staining was done alongside with HABP (Sigma-Aldrich, 385911-50, 1:100) and Streptavidin (Thermo Fisher, 10237202, 1:500). Nuclei were stained using Hoechst 33342 (Fisher scientific, 10150888, 1:10000). Embryos were washed between stains in PBS for 3×20 minutes. Hybridization chain Reaction (HCR) was performed as previously described^68^ with *Sox2* and *T/Bra* probes (Molecular Instruments). All mounting of embryos onto glass coverslips was done using ProLong^TM^Gold (Thermo fisher, P36930).

### Microsurgeries and transplants

A sharp tungsten or steel needle was used for all microsurgeries. Embryos were prepared and cultured as described in previous sections. For axial ablations, a piece of 100-200µm-long notochord or neural tube including its posterior end was identified under the stereoscope and removed after fast cuts around the tissue, care was taken to not damage notochord when removing neural tube and vice versa. For posterior PSM ablations, a rectangle of ∼200µmx300µm was removed bilaterally. For PD bulk RNAseq, a region of ∼100µmx400µm in the PD per embryo was dissected and harvested. For transplantation, cytoplasmic GFP embryos cultured in MMP inhibitor for 12hrs had the PD dissected shaped like a trapezoid (∼100µmx400µm) to ensure correct identification of anterior and posterior through the transfer, and transplanted into a stage matched wild type embryo where the PD had been removed. After transplantation embryos were imaged on a fluorescent stereomicroscope (Leica, MZ10F) and incubated as usual. After 10 hrs, host embryos were fixed, stained and imaged on a spinning disk confocal (Nikon CSU-W1 SoRa).

### AFM mapping and analysis

AFM measurements were taken on a custom-built combination of a Zeiss Axio Zoom.V16 JPK/Bruker CellHesion 200 AFM^69^ equipped with a motorised stage and PetriDish Heater™(JPK), in spectroscopy mode. Spherical polystyrene bead (microParticles GmbH) of 18.5µm in radius were glued to Arrow TL-1 cantilevers (NanoWorld) with spring constants of 0.041-0.117 N/m. Embryos were collected using the EC^67^ method, mounted either dorsally or ventrally on 35mm dishes with a thin layer of albumen (200µl), secured in place with a custom printed holder, submerged in Ringer’s solution and kept at 38°C during measurements. Measurements were conducted at a constant indentation speed of 10µm/s, at a setpoint force of 5nN. A grid of ∼300 points, with each measurement taken 20µm apart, was measured for each embryo. Measurements of each embryo took ∼1hr, after which the embryo was fixed, stained for Sox2 and Brachyury and imaged on a spinning disk confocal (Nikon CSU-W1 SoRa). Using the last somite location, the AFM measurement location was manually mapped to the confocal image, allowing the identification of the tissue identity of each measurement (notochord, PD, PSM, lateral tissues, neural plate or endoderm) by their protein expression and using other morphological features (e.g., cell density and notochord location from overlaying brightfield images). Data was processed using a custom MATLAB script^70^ to calculate the reduced apparent elastic modulus *K* = E/(1-*ν*^2^) from force-distance curves using the Hertz model^71^ (F=¾*K*√R*δ*^3^, where F is exerted force, R is the indenter radius, *δ* is indentation depth, E the Young’s modulus and *ν* the Poisson’s ratio). Here the setpoint force of 5nN results in a ∼5µm indentation which was small enough to satisfy the assumption of the Hertz model for data fitting, whilst big enough to allow strain transmission into the PD tissue well beyond the thin endoderm. For the stiffness gradient analysis, the median *K* of each position along the anterior to posterior axis for measurements identified as PD and PSM was selected.

### TiFM force measurement, loading and mechanical property analysis

The TiFM2.0 system^43^ was utilized to perform force loading, oscillatory rheology and force transmission measurements. The system was fitted with either a large handmade foil probe (100-150µm width), or AFM tipless cantilever probes (Budget sensors, AIO-TL spring constant 0.2N/m; Nanosensors TL-CONT-20 spring constant 0.2N/m; µmasch HQ:CSC38 spring constant 0.03N/m; Bruker MLCT-O10 spring constant 0.02N/m) in a single or double probe configuration, as described. Embryos were maintained on a 35mm glass bottom dish (VWR) with a thin layer of albumen (200µl). Cantilevers were inserted vertically into the tissue from the ventral side and imaged with a Zeiss Axio Observer 7 inverted fluorescent microscope (TiFM base) with a 5x or 10x objective, at 30fps. Probe movement is controlled by a piezoelectric actuator (Thorlabs, MDT693), position is detected by an interferometer (SmarAct) and cantilever position is tracked by detecting the maximum pixel intensity change (highest contrast line) marking the edge of the light blocking probe on the timelapse images. Live tracking of the probe tip against the interferometer positioning allows real-time readout and control (via the actuator) of forces on the cantilever inflicted by the tissue.

Sinusoidal oscillation using single probe configuration was applied to assess tissue deformability. At 0.1 or 0.5Hz, and 10 or 20 Volts (V), each test ran for 5-6 cycles. In MATLAB (R2025b, MathWorks), the middle 3 cycles were used for curve fitting identifying peaks and troughs using fminsearch function. Only fits with a coefficient of determination R^2^>0.9 and a root mean square error (RMSE<5µm) were included in the analysis. The amplitude of the fitted curve was reported. Measurements were performed sequentially from anterior to posterior or in reverse to control for potential artifacts due to measurement order. The relative position of each measurement to the end of the notochord was identified from the indentation sites imaged by Brachyury and nuclear staining, using a Zeiss Axio Observer fluorescent microscope, with a 10X objective.

Force measurement using double probe configuration was applied to measure stress transmission. Probes where inserted ∼400µm apart along the AP axis of the PD, and the anterior sending probe was moved in 15s intervals, in 10V steps. Position of the sending probe was recorded by the interferometer. A control sequence in air was performed to identify the location of the probes at no resistance. Apparent resistance at the sending probe was calculated by the differential positioning of the probe tip which indicates the cantilever deflection.

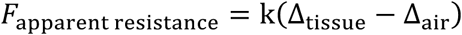

where *k* is the spring constant of the sending probe (*k*= 0.2 N/m) and Δ_tissue_ and Δ_air_ are the displacements of the probe tip relative to its cantilever location at the corresponding step in tissue and in air, respectively.

Transmitted force detected by the receiving probe was calculated as

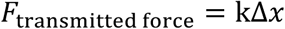

where *k* is the spring constant of the receiving probe (*k* = 0.03N/m) and Δ*x* is the change in receiving probe tip position from before to after each step.

### Playdough demonstration

Air dry modelling clay (ifergoo) of different colours was used. ∼2cm cubes were made and allowed to dry to stiffen. 3 cubes were stacked along the floor and gently pressed against a box. Videos and images were taken with horizontally placed phone on the box.

### Bulk RNA sequencing and data processing

10 somite stage embryos were cultured for 2hr after surgery for control and notochord ablation groups. PD tissues were then harvested and pooled from 5 embryos per biological replicate. Total RNA was extracted from each pool using the Picopure™ RNA Isolation Kit. RNA concentrations were measured using a NanoDrop One spectrophotometer (Thermo Scientific) and ranged from 14 to 32 ng/µL. Novogene performed RNA sample quality control and mRNA library preparation with poly(A) enrichment. Libraries were sequenced at Novogene on an Illumina NovaSeq X Plus to generate 150-bp paired-end reads.

Sequencing reads were processed using nf-core/rnaseq v3.21.0. Read quality was assessed with FastQC v0.12.1 (https://github.com/s-andrews/FastQC). Reads were aligned to the *Gallus gallus* reference genome (bGalGal1.mat.broiler.GRCg7b) using STAR v2.7.11b^72^, and transcript abundance was estimated using Salmon v1.10.3^73^. Transcript-level estimates were imported into R and summarised to gene-level counts using tximport v1.26.1^74^. Differential gene expression was analysed using DESeq2 v1.38.3^75^, with each experimental condition compared with the control using the Wald test and Benjamini-Hochberg correction. Principal component analysis was performed on variance-stabilised gene-level counts. Volcano plots show log₂ fold changes shrunk using apeglm^76^ against −log_10_ adjusted *P* values.

### Spatial transcriptomic analysis

#### Cross-species spatial projection

Single-cell RNA-sequencing data from the 10-somite-stage chicken posterior body were used as the query^50^ and spatial transcriptomic data from a human Carnegie stage 9 (CS9) embryo were used as the reference^25^. Cross-species mapping was performed using 11,154 non-redundant orthologue pairs. In Seurat v5.4.0^77^, 3,000 variable genes were selected from the human reference, and reciprocal principal component analysis (RPCA) transfer anchors were identified using the first 30 principal components. The chick embedding was aligned to the human reference using IntegrateEmbeddings. For each projected chick cell, the 15 nearest human reference cells were identified by cosine distance in the aligned 30-dimensional embedding. One of these neighbours was randomly selected as the spatial donor using a fixed random seed.

#### Construction of the posterior 2D spatial atlas

The human CS9 embryo was straightened in three dimensions using manually traced longitudinal trajectories from 19 tissue types, including NMPs, PSM, neural plate and somites. Where paired trajectories were available, corresponding points were matched by normalised arc length, and their midpoints were used to define tissue centrelines. Spatially regularised displacement fields were fitted on three-dimensional grids for whole-embryo registration and subsequent refinement of PSM–somite alignment.

Displacements were applied to all reference cells by trilinear interpolation, followed by transverse recentring, monotonic AP coordinate remapping and local transverse shear.

To construct the posterior 2D atlas, each human cell was assigned a transverse coordinate based on its offset from the smoothed local median position of its tissue or atlas band, and an anterior–posterior (AP) coordinate (v) derived from its registered Z position. Chick cells were projected onto the atlas by assigning them the spatial coordinates and tissue annotations of their matched human reference cells.

#### Expression normalisation

For all expression plots and gradient analyses, native RNA counts were log-normalised as follows:

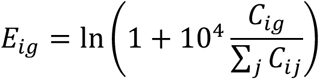

where *C_ig_* is the native RNA count of gene *g* in cell *i*, and the denominator represents the total RNA count across all native genes in that cell. *E_ig_*is hereafter referred to as log-normalised expression. Cells with zero counts for a given gene were included in the calculation of mean expression.

#### Visualisation of gene expression in UMAP embeddings

Gene expression in neuromesodermal progenitors (NMPs) was visualised using the original UMAP embeddings of each species. Expression values of NMPs were aggregated using the stat_summary_2d function in ggplot2 (bins = 42). Bins containing at least three NMPs were coloured according to their mean log-normalised expression. All cells in the corresponding embedding were displayed in grey.

#### Spatial expression heatmaps

Local gene expression was visualised using the posterior 2D atlas coordinates. Log-normalised expression sums and cell counts were accumulated on a regular grid with a spacing of 10 coordinate units. Both grids were smoothed using a Gaussian kernel with standard deviations of 40 units along the transverse axis and 70 units along the AP axis. Local mean expression was calculated by dividing the smoothed expression sum by the smoothed cell count. Heatmaps were restricted to the reference tissue outlines. Colour limits were determined independently for each gene and species using the 2nd and 98th percentiles of the positive grid values.

#### Tissue-specific anterior–posterior expression profiles

For each species, cells were grouped by reference tissue and assigned to 200-unit bins along the AP axis. Binning was performed using either the AP coordinate of the posterior 2D atlas or the registered Z coordinate. Bins containing at least 15 cells were retained. For profiles based on registered Z coordinates, the analysis was restricted to the interval −1,100 to 1,700, with at least five distinct human reference cell identities required per bin. Mean log-normalised expression was plotted against the mean AP position of the cells in each bin, with consecutive points connected without smoothing.

#### Identification and ranking of AP expression gradients

For each species, cells from the four tissues in the posterior 2D atlas were pooled, and mean log-normalised expression was calculated in 200-unit bins containing at least 15 cells. The AP coordinate was defined as −*v*, so larger values indicate more posterior positions. For each gene, Spearman’s *ρ* was calculated between mean log-normalised expression and mean AP position across bins. Genes with *ρ* ≥ 0.6 were retained when the slope from an ordinary least-squares regression had the same sign as *ρ*. Slopes were expressed per 1,000 AP units. Candidates were ranked by absolute slope within each species and direction.

### Imaging

Unless otherwise specified, still images of live embryos were taken on stereomicroscopes (Zeiss Stemi 508 with a KERN optics ODC832 camera, Leica MZ10F). Fixed embryos where imaged as wholemounts using a Zeiss Axio Observer 7 widefield microscope with a 10x air objective. Confocal images were taken on a Nikon CSU-W1 SoRa spinning disk confocal (LWD 20x water immersion objective and a LWD 40x water immersion objective (z-steps at 3µm)), or a Zeiss 880 laser scanning microscope with a 20x objective, or a Leica SP8 laser scanning microscope, 40x oil objective. Live imaging of DiI injections was taken on a Leica SP5 laser scanning microscope with a 20x objective (z-steps at 5µm, t-steps at 3-5min). For live timelapse imaging of the FuChi line, embryos were treated for 10hrs with 100µM MMP inhibitor or DMSO, then mounted on 4 well µ-slide (Ibidi, 80426) with a thin layer of culture medium (200µl) and 100µM MMP inhibitor, ventral side down, and kept at 38°C during imaging. Images with the Nikon CSU-W1 SoRa spinning disk confocal, LWD 20x water objective were taken at 10-minute intervals, with a z-step of 3µm. Images were stitched using the NIS-Elements AR software where applicable.

### Quantification and statistical analysis

All images were analysed and visualized with Fiji ImageJ (NIH). Embryo growth rate was calculated by measuring the length of the body axis from the 3^rd^ somite to the end of the PD, on brightfield images, at the start and end of treatment. PD length was manually measured from confocal maximum intensity projections, with Sox2 and Brachyury stains to identity the progenitor cells. PD thickness was measured from confocal orthogonal views.

ECM pattern analysis: Percentage of area covered by the extracellular matrix was calculated from maximum intensity projections spanning the ventral side of the embryo. The PD area was identified by Brachyury and Sox2 stains where available, and also by notochord width. A mask of the ECM was generated, by subtracting background, thresholding and manually inspecting, and the area inside the PD the mask covered was measured. For immunostaining intensity quantification, the target fluorescence intensity in the PD was normalized to nuclei intensity, then the sum of z slices was measured along a line of equal thickness to the notochord. Anterior to posterior position in PD was normalized along the line connecting the end of the notochord to the posterior end of Brachyury expression.

Stiffness to protein level correlation: Sox2 and Brachyury immunostaining intensity was calculated for first 7 z-slices (21µm depth), matched to the XY location of AFM measurement and approximate effective strain depth. Intensity of Sox2 was normalized to intensity in the neural tube adjacent to the last pair of somites, intensity of brachyury was normalized to intensity of notochord adjacent to the last pair of somites. Intensity value was then correlated to apparent reduced elastic modulus (*K*) measured by AFM at the same location of the PD tissue.

CytoGFP graft intensity along the PSM was measured from maximum intensity projected confocal images, along a line with a width of 50µm. The PSM was identified from Brachyury stain and cell density. Intensity was normalized to the PD as the fluorescence intensity (expression of the transgenic GFP) varies significantly between individual donor embryos.

Cell shape analysis: Masks were generated using Cellpose^78^ cyto2 model with nuclei (Hoechst) and membrane (membrane-GFP) markers and manually inspected for accuracy. The perimeter (P), area (A), long axis (longest line from the centre of the cell x2), d_max_ (longest line connecting two points across the membrane), short axis (d_min_, shortest line from centre of cell x2) and angle relative to anterior posterior axis was calculated in Matlab. Cell parameters extracted were: Cell aspect ratio (d_max_/d_min_), roundness (4A/(***π***d_max_)), circularity (4***π***A/P^2^) and shape index (P/√A). A linear regression was fit from anterior to posterior and the slope was tested under a gaussian distribution against 0, using two tailed t-test.

Somite size quantification: Somites were identified from nuclei stains imaged on Zeiss Axio observer, 10x magnification. Z plane with widest cross-sectional area was manually selected. Somites where segmented using Cellpose-napari^78^, and manually corrected. Mask areas were quantified in python. Both sets of somites were included in the analysis for each sample.

Cell density quantification: Images were smoothed in Fiji using a median filter with a radius of 1 pixel before nuclear segmentation. Nuclei were segmented independently in each z-plane using the cpdino-vitb model in Cellpose^78^ v4.2.1.1. Masks that overlapped by more than 40% in adjacent z-planes were counted as a single nucleus. Z-planes were excluded when nuclear masks covered less than 60% of the analysed area in the PD or less than 50% in the PSM. Visual inspection confirmed that these thresholds identified deeper planes where reduced image quality made segmentation unreliable. Nuclear density was calculated by dividing the number of unique nuclei by the analysed volume. The analysed volume was calculated by multiplying the fixed XY area by the z-step size (3 μm) and the number of retained z-planes.

FuChi line cell tracking: Images were maximum intensity projected using NIS Elements AR software, and stitched on Fiji (ImageJ, NIH) with a global stitching plugin^79^. Videos where then manually registered to the end of the notochord, using the manual drift correction plugin. Nuclei in individual channels where segmented using Cellpose-SAM^80^ and tracks calculated in TrackMate^81^. Median track quality was calculated for all red and green channels, and tracks with lower quality than the median were excluded from the analysis. Start location of track was used to assign track identity (Anterior PD, Posterior PD, PSM, Notochord or streak). For track directions, the AP axis was defined as running 90-270°, the angle between the position of the 1^st^ and last cell in each track was then calculated. Mean squared displacement (MSD) was calculated using msdanalyzer^82^, and fitted to each individual track. The average MSD curve of each biological sample was reported. The apparent diffusion coefficient (D) was calculated in 2D by fitting a straight line to the MSD curve, where D = slope/4. The anomalous diffusion exponent (α) was calculated from a linear fit in log-log space and was *MSD=Kt^α^* (*t* is time, *K* is a magnitude constant). We reported median D and α as the tracking data was non-parametric.

DiI label tracking: Maximum intensity projected z-stacks were loaded in Fiji and tracked with the manual tracking plugin. The user identifies a DiI-labelled cell and click on it to record coordinates over time steps. Tracks were registered to the AP and ML coordinates of the embryo for further analysis. Cell motility is measured by fitting the mean square displacement (MSD) of the tracks with a directional component (v) and a diffusion component (D) where *MSD = 4Dt + v^2^t^2^* (t is time).

Hybridized Chain Reaction quantification: Each region of interest z-stack was projected into a single 2D image by averaging intensities across the z-stack. Background was subtracted in Fiji using a rolling-ball radius of 200 pixels. The projections were resampled in MATLAB with one sample per 9×9 pixels of the original projection. For each channel, fluorescence intensities were rescaled to 0-1 using the minimum and maximum pixel intensities observed across all analysed images^83^. To assess how *Sox2* and *Brachyury* signals varied together, each resampled 9×9-pixel location with non-zero signal in both channels was plotted. A single representative point (medoid) was selected for each region using MATLAB’s kmedoids function with squared Euclidean distance. The *Sox2* and *Brachyury* coordinates of the medoids were then averaged across embryos within each region and treatment group.

Figure presentation: Data was plotted and statistics were calculated with Prism 11 for MacOS (GraphPad), Matlab R2025b (Mathworks) or python 3.12.4. Specific statistical tests are described in the Figure legends. Chat GPT was used for code generation and optimization in some data processing steps, with manual proofreading and checking.

## Supplemental information

**Figure S1.**
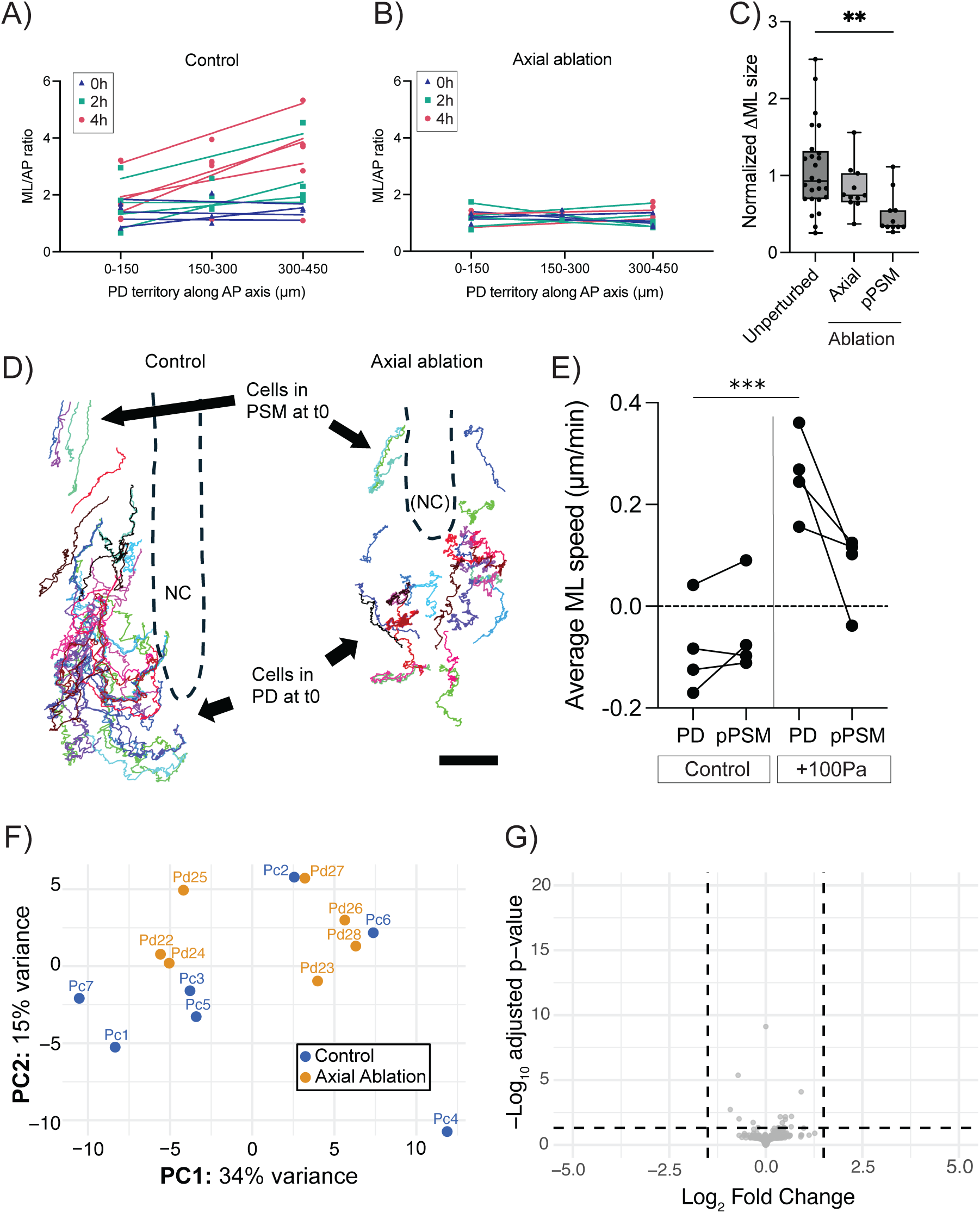
PD deformation, cell tracks and transcriptional response to axial stress changes. Related to Figure 1**. A,B.** Aspect ratio (ML/AP) of DiI labelled clusters along territories of 150µm length of the AP axis. Lines: linear regression of aspect ratio. Gradients of lines were used in Figure 1J (n=4 control, n=3 axial ablated). **C.** Change in ML size between 0 and 4hrs normalized to original size for unperturbed, axial ablated and pPSM ablated (n=25,11,12 respectively). Ordinary one-way ANOVA, Dunnett’s multiple comparison. Unperturbed vs axial ablated n.s p=0.242, unperturbed vs pPSM ablation **p=0.002. **D.** Examples of individual tracks (duration: 12-18hrs) of DiI-labelled PD and PSM cells from representative timelapse movies (control and axial ablation). PSM cells converge similarly in both conditions whereas PD cells’ long-term trajectories around the advancing axis are lost in axial ablation. Scale bar: 100µm. **E.** Rescue of average cell speeds along the ML axis (n=4 axial ablated cantilever-off embryos, n=4 axial ablated cantilever-on embryos). Regions contain 15-30 tracked cells contributing >200 speed measurements at 5 min imaging intervals. Two-tailed t-test, PD vs PD+100Pa ***p=0.0015, pPSM vs pPSM +100Pa n.s. p=0.0848. **F,G.** Bulk sequencing comparison of 10-somite stage control vs axial ablated PD samples. **F.** Principal component analysis (PCA) of the PDs (n=7 biological repeats each for control and axial ablation groups). **G.** Volcano plot of differentially expressed genes (DEGs) between control and axial ablation embryos. Grey dots indicate non-significant genes (adjusted p>0.05 and absolute log_2_ fold change ≥ 1.5).

**Figure S2.**
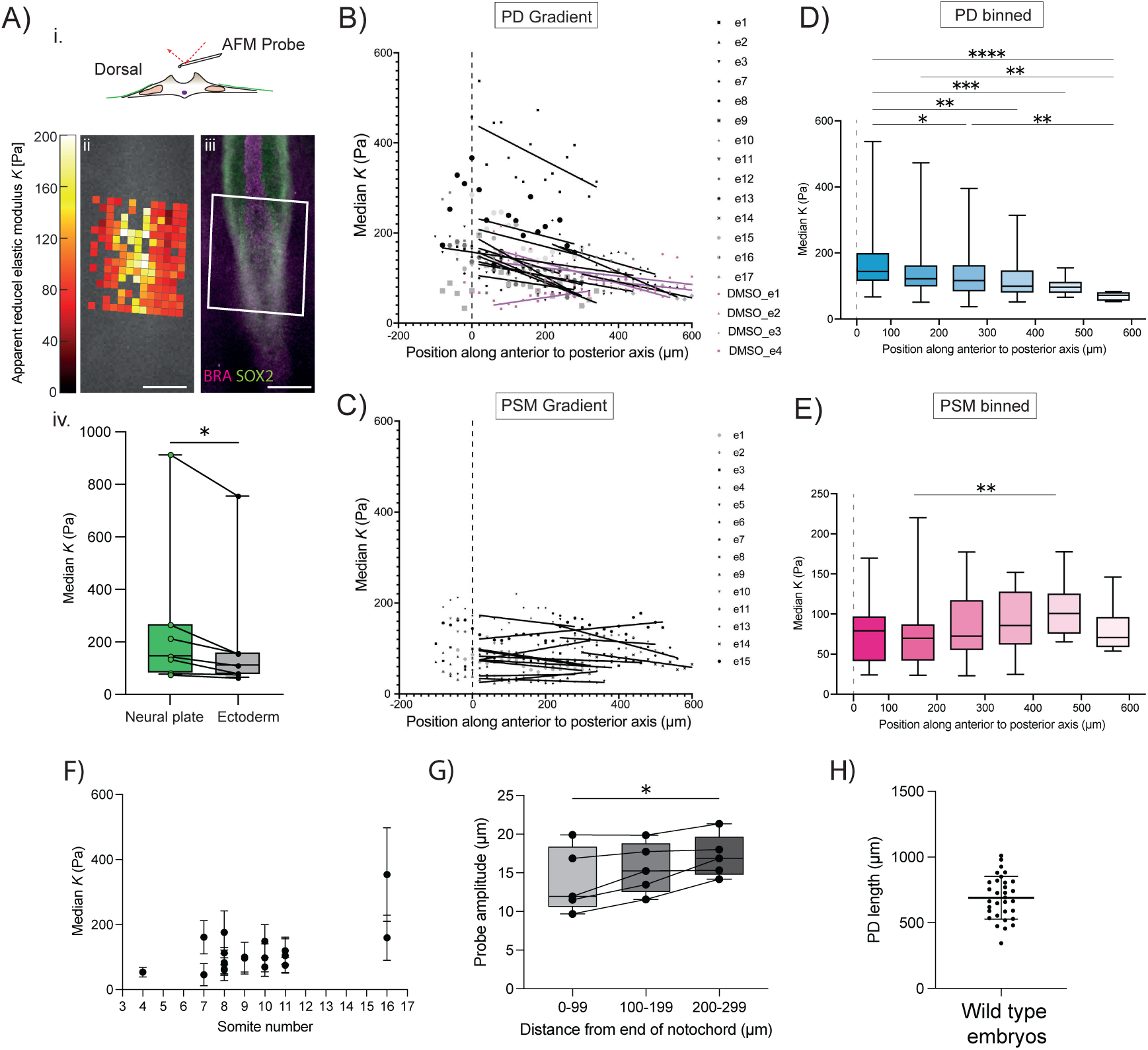
Mechanical measurements of the PD and force transmission model. Related to Figure 2**. A. i.** Schematic of indentation with AFM cantilever on the dorsal side of embryo. **ii.** Example heatmap of dorsal stiffness measurements. **iii.** Immunofluorescent extended depth of focus projected widefield image of SOX2 and Brachyury (BRA), white box marks the AFM mapped area. Scale bar: 200µm. **iv.** Median apparent reduced elastic modulus (*K*). Boxplot shows median, interquartile range, maximum and minimum. n= 8 embryos. Two-tailed paired t-test, neural plate vs non-neural ectoderm *p=0.0252. **B,C.** Median *K* for PD and corresponding PSM in each measured embryo along the AP axis, with 0 marking the end of the notochord. Lines: linear regressions (per embryo). In magenta, DMSO control embryos measured during inhibition experiments in Figure 4. n=18,14 for B and C, respectively. **D,E.** Data in B and C, binned into 100µm groups. In D: 1-100 bin n=55, 120-200 bin n=55, 220-300 bin n=60, 320-400 bin n=29, 420-500 bin n=19, 520-600 n=8. In E: 1-100 bin n=55, 120-200 bin n=55, 220-300 bin n=66, 320-400 bin n=36, 420-500 bin n=23, 520-600 n=9. Boxplots show median, interquartile range, maximum and minimum values. Dunn’s multiple comparison test. In D: 1-100 vs 220-300 *p=0.0303, 1-100 vs 320-400 **p=0.008, 1-100 vs 420-500 ***p=0.0005, 1-100 vs 520-600 ****p<0.0001, 120-200 vs 520-600 **p=0.0014, 220-300 vs 520-600 **p=0.0079, all other comparisons n.s. p>0.05. In E: 120-200 vs 420-500 **p=0.0076, all other comparisons n.s. p>0.05. **F.** Median *K* of entire regions of each embryo, compared to the number of somites as an indicator of developmental stages. Error bars are ±SD. **G.** TiFM amplitude measurements binned into 100µm regions, paired across the same embryos, n=5. Boxplot shows median, interquartile range, maximum and minimum values. One-way ANOVA, paired Tukey’s multiple comparison test, 0-99 vs 100-199 n.s. p=0.0992, 0-99 vs 200-299 *p=0.0397, 100-199 vs 200-299 n.s. p=0.145. **H.** Manual measurements of PD length, based off immunofluorescent images of SOX2 and BRA stained embryos. Line shows mean±SD, n=32.

**Figure S3.**
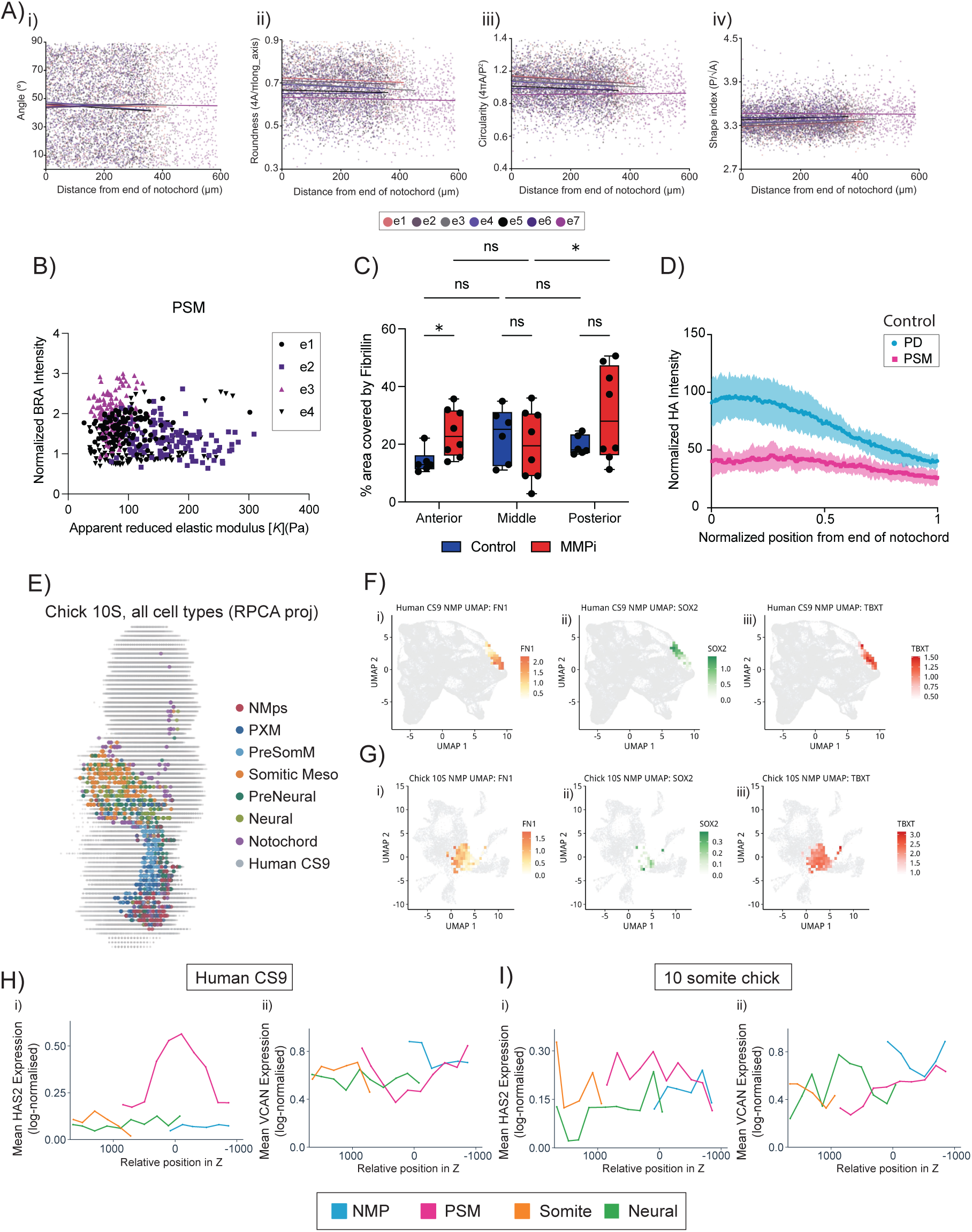
Cell shape parameters and extracellular matrix components in the PD of HH10 chicken embryos. Related to Figure 3**. A.** Cell shape parameters of PD cells along the AP axis, with 0 marking the end of the notochord. n=7 embryos, linear regressions: **i.** Angle of long axis orientation, with 90° pointing to anterior. Two-tailed t-test of slope to 0 n.s. p=0.32. **ii.** Roundness of cell shape, two tailed t-test of slope to 0 *p=0.01. **iii.** Circularity, two tailed t-test of slope to 0 *p=0.01. **iv.** Shape index, two-tailed t-test of slope to 0 *p=0.01. Note that the significant slopes are very small compared to the variability thus unlikely to be meaningful gradients. **B.** Correlation between *K* from PSM AFM measurements and normalized BRA immunofluorescent intensity levels from confocal images. Fluorescent intensity from top 21µm of depth, corresponding to approximate stiffness sensing depth. n=4. **C.** Percentage of area of PD covered by fibrillin, calculated from confocal maximum intensity projection of ventral z-slices. n=6 control, n=8 MMPi. Tukey’s multiple comparison test, control vs MMPi, anterior *p=0.0136; middle vs posterior, MMPi *p=0.0193. All other comparisons n.s. p>0.05. **D.** Hyaluronic acid (HA) intensity gradient, normalised to nuclear stain, in PD and PSM along normalized AP axis, in controls. Dark line shows mean, and shaded area is ±SD. n=8. **E.** RPCA projection of 10s chicken single cell data onto the spatial transcriptome of a human CS9 embryo. **F,G**. UMAP showing FN1 (**i**), Sox2 (**ii**) and TBXT (**iii**), in neuromesodermal progenitors (NMPs) from the human CS9 embryo (F) and the 10-somite-stage chick embryo (G). **H.** Anterior to posterior average expression of Versican (VCAN) and Hyaluronic acid protein (HAS2) in human CS9 and 10s chick embryos.

**Figure S4.**
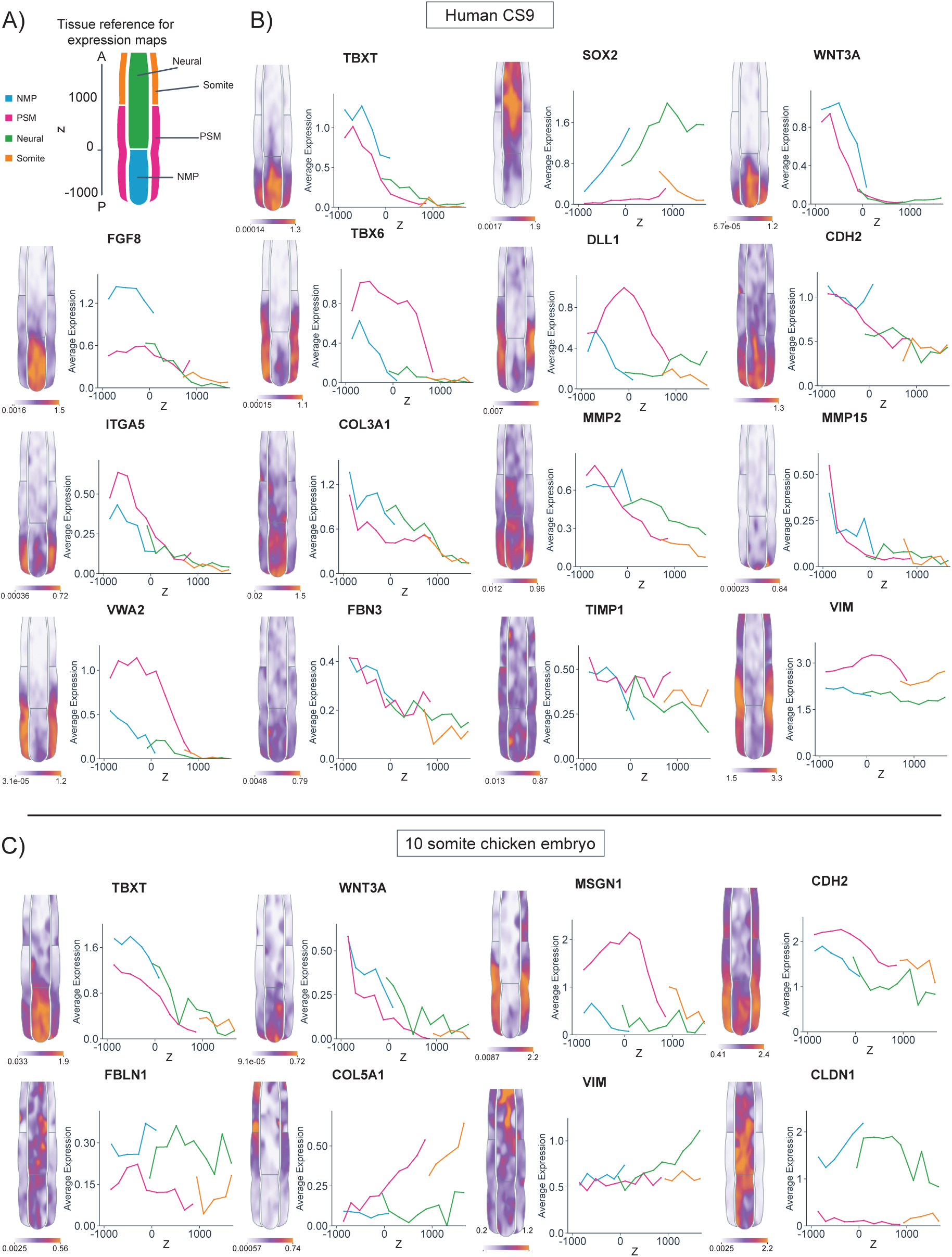
Spatial expression of selected genes of interest. Related to Figure 3**. A.** Map of average tissue territories. **B.** Average expression of selected genes of interest in human CS9 embryo data. **C.** Average expression of selected genes of interest in 10-somite-stage projected chick single cell sequencing data

**Figure S5.**
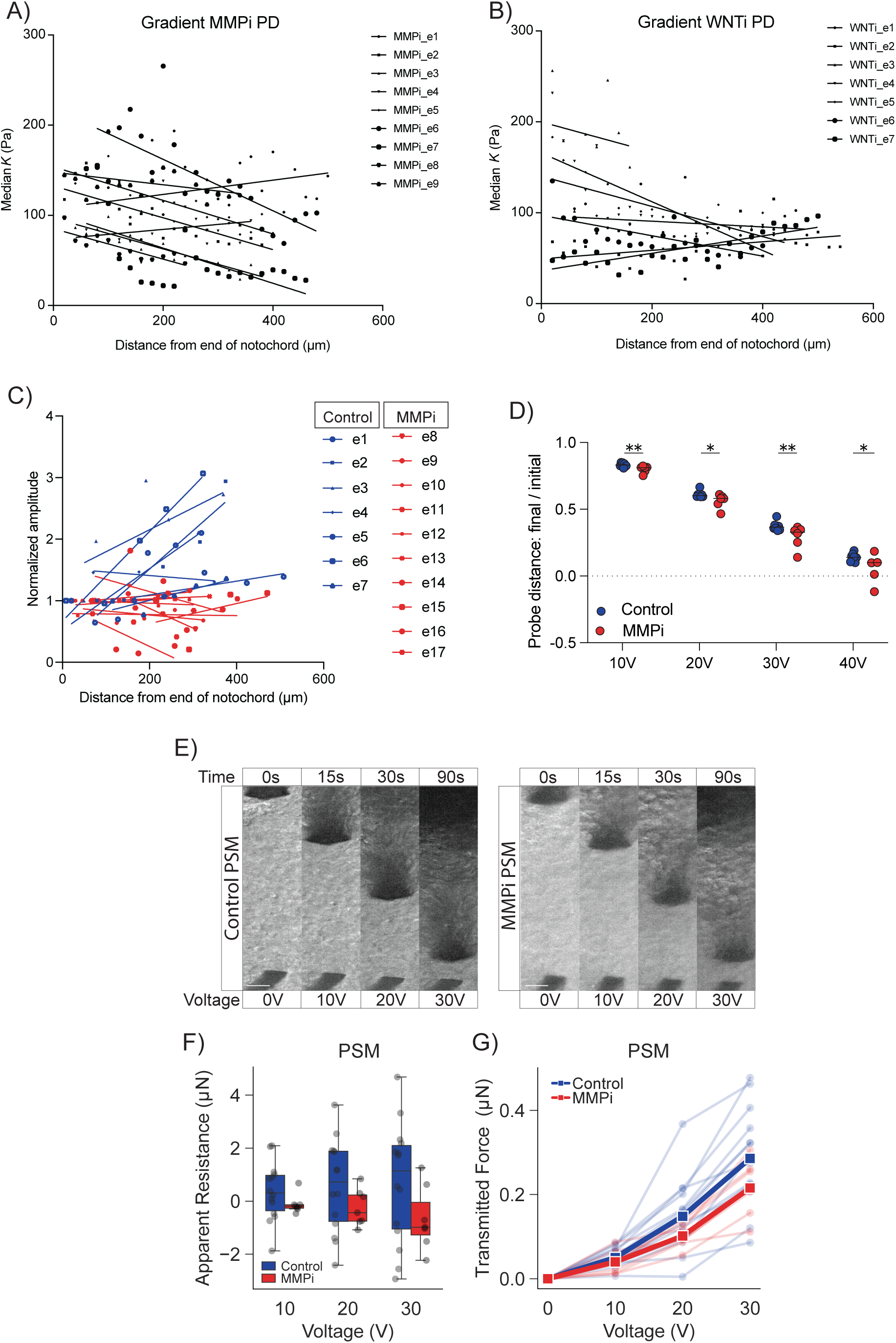
Mechanical measurements in MMP-inhibited and Wnt-inhibited samples and force transmission in the PSM. Related to Figure 4**,5. A,B**. Median *K* for PD in each measured embryo along the AP axis, with 0 defined as the end of the notochord. Black line shows linear regression of each individual sample. C. TiFM amplitudes normalized to the closest measurement to notochord end. Plotted against distance from notochord end (0). Lines: linear regressions for individual embryos. D. Force transmission experiment. Quantification of data in Figure 5B. Sending probe spring constant 0.2N/m, detecting probe spring constant 0.02N/m. Final probe distance divided by initial probe distance. Šídák’s multiple comparison test, n=8 Control and n=7 MMPi, 10V **p=0.0078, 20V *p=0.0165, 30V **p=0.0093, 40V *p=0.0116. **E.** Example timeseries of probes in the PSM. Top probe is the sending probe and bottom probe is the detecting probe. Scale bar: 50µm. **F.** Apparent resistance of PSM in Control vs MMPi (GM6001) samples. One-tailed Mann-Whitney U test, n=14 control and n=7 MMPi, 10V n.s. p=0.0984, 20V n.s. p=0.161, 30V n.s. p=0.112. **G.** Transmitted force in PSM of Control vs MMPi samples. One-tail Mann Whitney U test, n=14 control and n=7 MMPi, 10v n.s. p=0.2, 20V n.s. p=0.0642, 30V n.s. p=0.0642.

**Figure S6.**
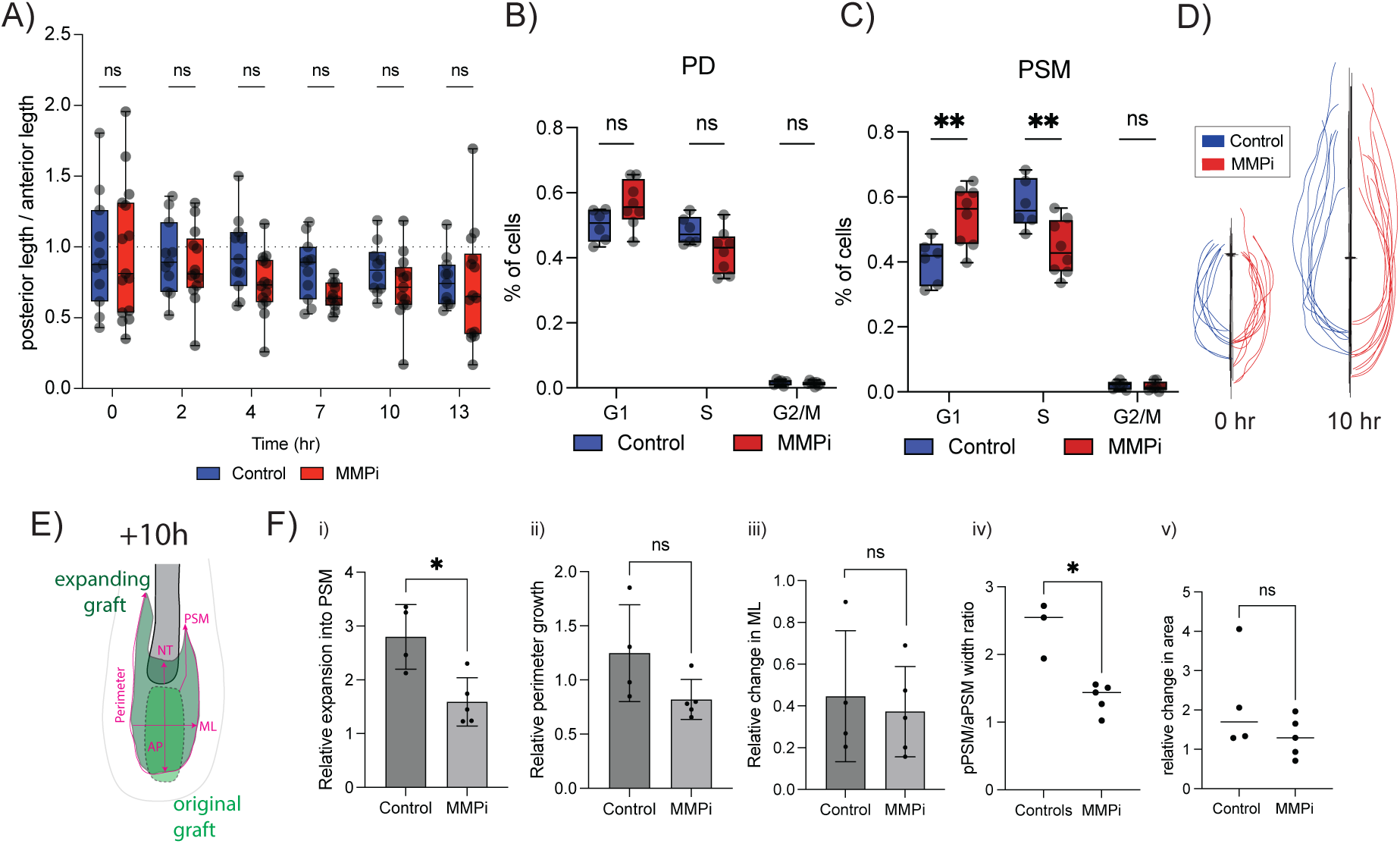
Cell contributions to the PSM under MMP inhibition. Related to Figure 6**. A.** Length ratio of posterior vs. anterior labelled clusters over time. Šídák’s multiple comparison test, n=11 control, n=15 MMPi, all comparisons are n.s. p>0.05. **B,C.** Percentage of total cells in PD or PSM that are expressing G1 cell cycle marker (hCDT1) or S cell cycle marker (hGMNN) or both, indicating G2/M phase. n=6 control, n=8 MMPi. In PD (B) Šídák’s multiple comparison test for all comparisons n.s. p>0.05. In PSM (C) Šídák’s multiple comparison test Control vs MMPi, G1 **p=0.0016, S **p=0.0023, G2/M n.s. p=0.999. **D.** Outlines of each PSM derived from cytoGFP PD transplants (See also Figure 6J). All outlines aligned by the end of the notochord (horizontal black line), vertical black line is midline of embryo. **E.** Diagram showing additional measurements on fluorescent widefield images of transplants. **F.** Quantifications of measurements detailed in E, two-tailed Welch’s t-test, n=4 control, n=5 MMPi. **i.** Expansion into PSM relative to initial contribution of transplant into PSM. Mean±SD. *p=0.018. **ii.** Perimeter of transplant, relative to initial perimeter. Bar chart shows mean±SD, n.s. p=0.151. **iii.** Medial lateral (ML) size relative to initial size of transplant, bar chart shows median±SD, n.s. p=0.704. **iv.** posterior PSM (pPSM) divided by anterior PSM (aPSM) width, indicating more triangular (control) or square (MMPi) shape of transplants. Line is mean, *p=0.03. **v.** Area relative to initial area, line is mean, n.s. p=0.276.

**Figure S7.**
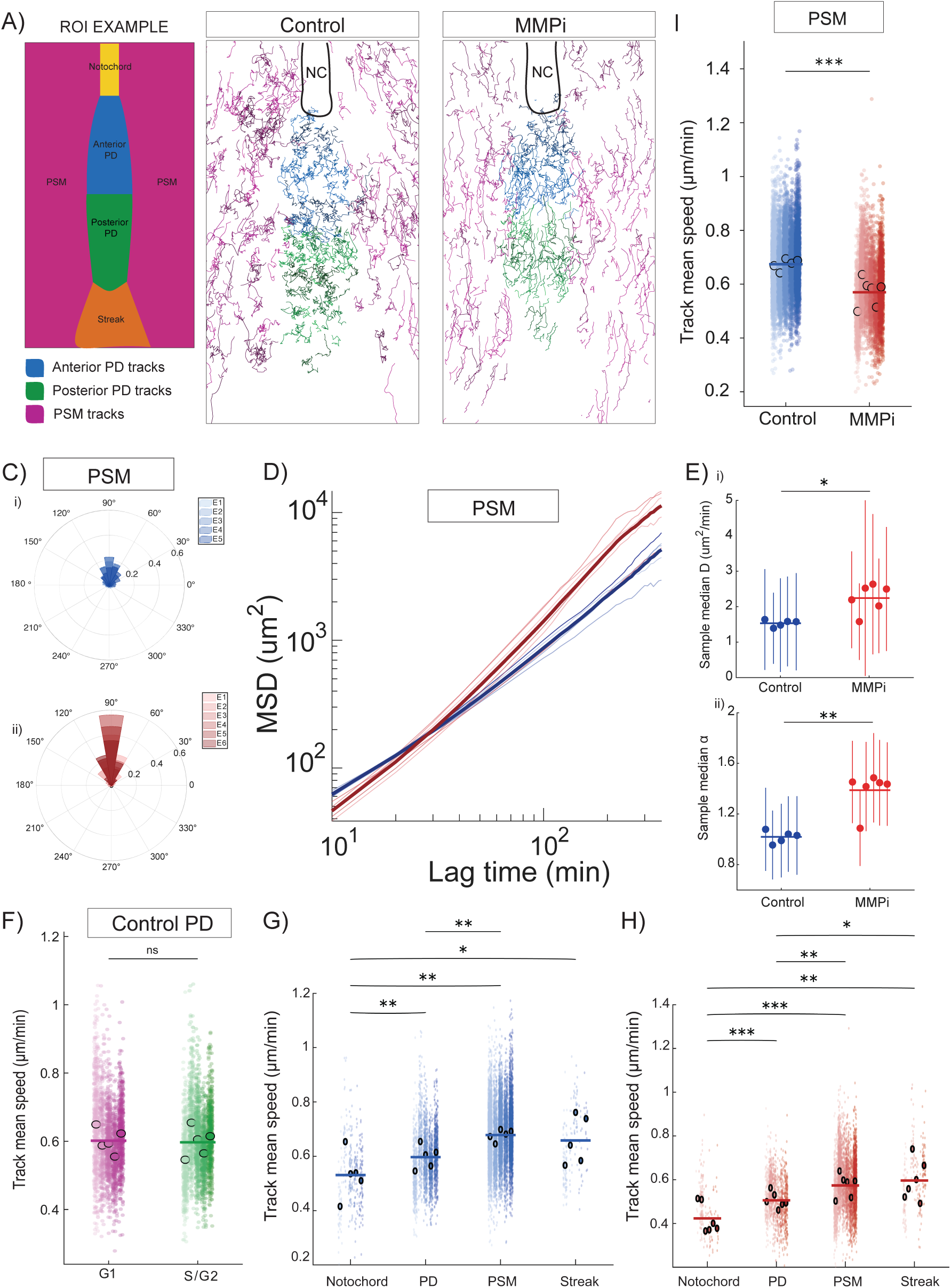
Single cell tracking of FuChi transgenic embryos. Related to Figure 6**. A.** Identification of different regions of interest (ROIs) for tracking and filtering. Presomitic mesoderm (PSM), anterior and posterior progenitor domain (PD, defined here as 600µm from the notochord end), notochord (NC) and streak (primitive streak remanent for HH9-10 embryos). Example of Control and MMPi cell tracks. **B.** Presomitic mesoderm cell speeds, nested analysis. Plots show raw tracks, large dots mark median and lines mark mean of medians. N=5 control and N=6 MMPi, with n=2398,1195,1958,1080,1943 and n=701,1096,402,572, 540,1162 tracks, respectively. Mixed-effect ANOVA ***p=0.00039. **C.** Track direction, where 90° is anterior and 270° is posterior. Calculated as angle from initial to final cell position, for PSM tracks in Control (**i**) and MMPi (**ii**). **D.** Mean squared displacement (MSD) in PSM. Translucent lines are mean MSD of tracks in each embryo. Solid line is the mean of sample mean MSD of tracks. **E. i.** Mean diffusion coefficient (*D*) and **ii.** mean anomalous diffusion exponent (*α*) calculated from each individual track, error bars represent ±SD. Two-tailed Welch’s t-test for **i.** *p=0.0188, **ii.** **p=0.0013. **F.** Comparing tracks from cells in G1, expressing hCDT1, and cells in S/G2, expressing hGMNN. Mixed-effect ANOVA shows no significant difference, n.s. p>0.05. **G,H.** Comparing tracks from all ROIs, showing expected differences in cell motility. For Control (G) Holm-corrected mix effect comparison: notochord vs PD **p=0.0092, notochord vs PSM **p=0.0033, notochord vs streak *p=0.0117, PD vs PSM **p=0.0004, PD vs streak n.s. p=0.0808, PSM vs streak n.s. p=0.585. For MMPi (H) Holm-corrected mix effect comparison: notochord vs PD ***p=0.0007, notochord vs PSM ***p=0.00036, notochord vs streak **p=0.00039, PD vs PSM **p=0.0011, PD vs streak *p=0.0372, PSM vs streak n.s. p=0.390.

**Figure S8.**
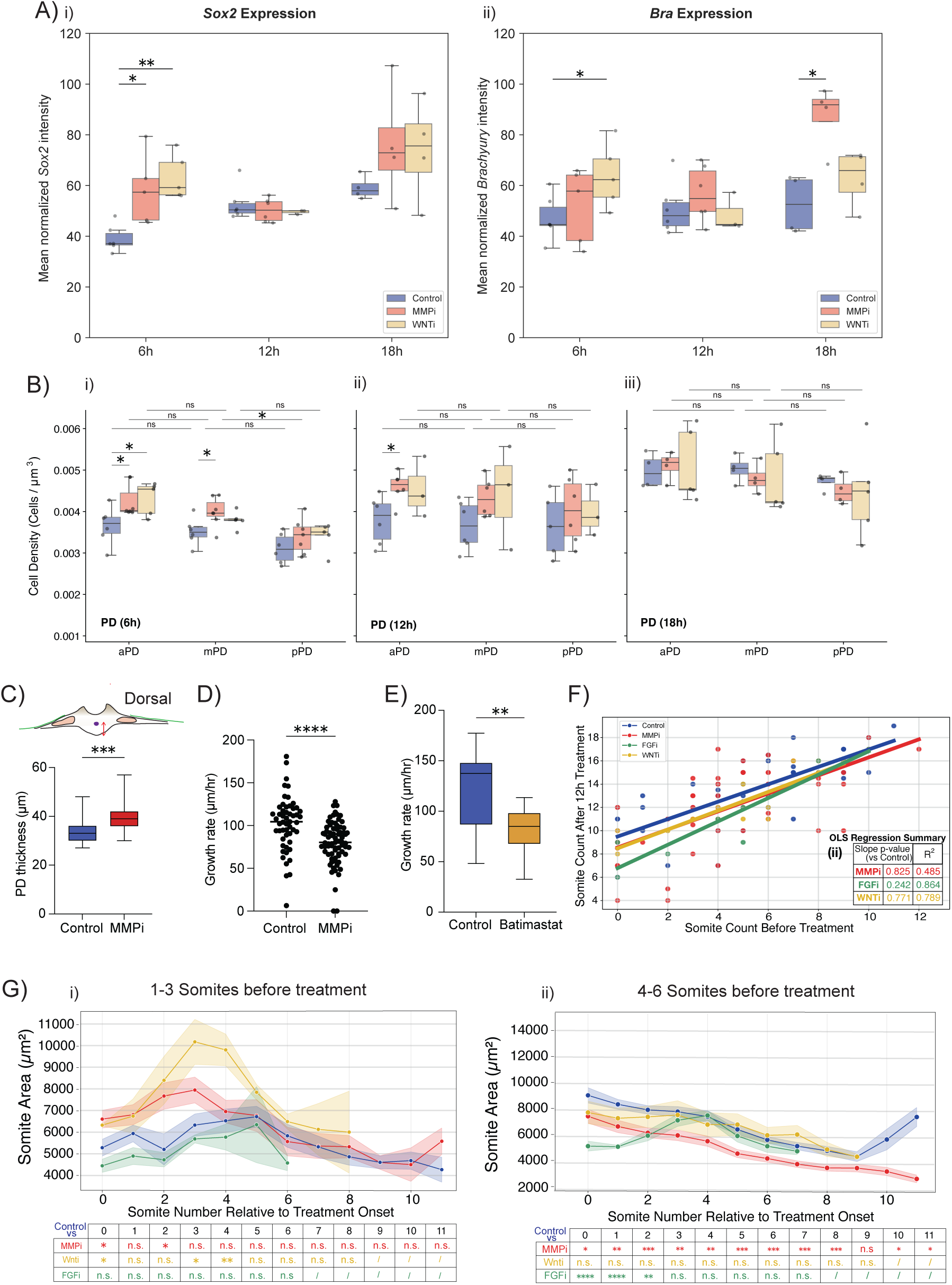
**Changes in gene expression and morphological changes in embryo growth after loss of stiffens gradient**. Related to Figure 7. A. Normalized *Sox2* (i) and *Brachyury* (ii) expression levels. Medoid per embryo normalised to cell density. Boxplot showing median, interquartile range, maximum and minimum values. For 6hr, 12hr and 18 control n=6,6,4; MMPi n=5,6,4; WNTi n=5,3,4 respectively. Two-tailed Mann-Whitney U test. **i.** 6hr control vs MMPi *p=0.0173, control vs WNTi **p=0.0043; **ii.** 6hr control vs WNTi *p=0.0303, 18hr control vs MMPi *p=0.0285. All other comparisons n.s. p>0.05. **B.** Cell density in anterior, middle and posterior PD (aPD, mPD and pPD respectively). Boxplot showing mean, interquartile range, maximum and minimum values. Two-tailed Mann-Whitney U test. In **i.** 6hr treatment: aPD: control vs MMPi ** p=0.00699, control vs WNTi ** p=0.00866; mPD: control vs MMPi * p=0.0367, control vs WNTi * p=0.0.411; pPD: control vs WNTi *p=0.0286; MMPi mPD vs MMPi pPD *p=0.0379. All other comparisons n.s. (p>0.05). **ii.** 12hr treatment: aPD control vs MMPi **p= 0.00758. All other comparisons n.s. (p>0.05). **iii.** 18hr treatment: All comparisons n.s. (p>0.05). **C.** PD thickness, for embryos treated for 12hrs, measured as indicated by the schematic: from confocal stacks, distance from top of the notochord to the ventral surface of the PD. n=19 control, n=23 MMPi. Two-tailed t-test ***p=0.002. **D.** Growth rate of body axis after 18hrs of MMP inhibitor (GM6001) treatment. Two-tailed Mann-Whitney U test, n=53 control, n=73 inhibited, ****p<0.0001. **E.** Growth rate of body axis for alternative MMP inhibitor, Batimastat. n=21 control, n=20 Batimastat, Two-tailed Mann-Whitney U test **p=0.0011. **F.** Somitogenesis under different treatments, slope: linear regression. **ii.** f-test slope comparison. **G.** Somite area by somite number at treatment onset, where 1 is the 1^st^ somite formed after treatment started. Shaded area represents ±s.e.m. **i.** Samples with 1-3 somites before treatment: n=5 control, n=8 MMPi, n=1 FGFi, n=2 WNTi. Control vs MMPi: two-tailed Welch’s test. At somite: 0 *p=0.0313, 1 n.s. p=0.164, 2 *p=0.0169, 3 n.s. p=0.0517, 4 n.s. p=0.576, 5 n.s. p=0.959, 6 n.s. p=0.755, 7 n.s. p=0.959, 8 n.s. p=0.482, 9 n.s. p=0.988, 10 n.s. p=0.838, 11 n.s. p=0.217. Control vs WNTi: two-tailed Welch’s test. At somite: 0 *p=0.0426, 1 n.s. p=0.408, 2 n.s. p=0.0534, 3 *p=0.0244, 4 **p=0.00975, 5 n.s p=0.0857, 6 n.s. p=0.324, 7 n.s. p=0.566, 8 n.s. p=0.611. Control vs FGFi: two-tailed Welch’s test. At somite: 0 n.s. p=0.156, 1 n.s. p=0.143, 2 n.s. p=0.559, 3 n.s. p=0.276, 4 n.s. p=0.416, 5 n.s. p=0.868, 6 n.s. p=0.0925. **ii.** Samples with 4-6 somites before treatment: n=14 control, n=14 MMPi, n=3 FGFi, n=6 WNTi. Control vs MMPi: one-tailed Welch’s test (H_1_: Control>MMPi). At somite: 0 *p=0.0456, 1 **p=0.00705, 2 ***p=0.00073, 3 **p=0.00195, 4 **p=0.00255, 5 ***p=0.00037, 6 ***p=0.00034, 7 ***p=0.00067, 8 ***p=0.00318, 9 n.s. p=0.0751, 10 *p=0.0157, 11 *p=0.0139. Control vs WNTi: one-tailed Welch’s test (H_1_: Control > WNTi). At somite: 0 n.s. p=0.220, 1 n.s. p=0.229, 2 n.s. p=0.545, 3 n.s. p=0.831, 4 n.s. p=0.560, 5 n.s. p=0.697, 6 n.s. p=0.615, 7 n.s. p=0.306, 8 n.s. p=0.879, 9 n.s. p=0.966. Control vs FGFi: one-tailed Welch’s test (H_1_: Control > FGFi). At somite: 0 ****p<0.0001, 1 ****p<0.0001, 2 **p=0.00144, 3 n.s. p=0.291, 4 n.s. p=0.876, 5 n.s. p=0.418, 6 n.s. p=0.388, 7 n.s. p=0.319.

## Supplemental Movies

**Movie S1**: Control (DMSO) treatment of FuChi transgenic embryo imaged on Spinning Disk confocal, maximum intensity projection, 10min time interval. Left panel shows merge of G1 (hCDT1, Magenta) and S/G2 (hGMNN, Green). On the right panels: 100 representative tracks overlaid on maximum intensity projection of hGMNN channel, for Anterior PD, Posterior PD and PSM (left to right). Scale bars for all, 100µm.

**Movie S2**: MMP inhibitor treatment of FuChi transgenic embryo imaged on Spinning Disk confocal, maximum intensity projection, 10min time interval. Left panel shows merge of G1 (hCDT1, Magenta) and S/G2 (hGMNN, Green). On the right panels: 100 representative tracks overlaid on maximum intensity projection of hGMNN channel, for Anterior PD, Posterior PD and PSM (left to right). Scale bars for all, 100µm.

## References

1. Oster, G.F., Murray, J.D., and Harris, A.K. (1983). Mechanical aspects of mesenchymal morphogenesis. Development 78, 83–125. 10.1242/DEV.78.1.83.

2. Odell, G.M., Oster, G., Alberch, P., and Burnside, B. (1981). The mechanical basis of morphogenesis: I. Epithelial folding and invagination. Dev. Biol. 85, 446–462. 10.1016/0012-1606(81)90276-1.

3. Guillot, C., and Lecuit, T. (2013). Mechanics of epithelial tissue homeostasis and morphogenesis. Preprint at American Association for the Advancement of Science, 10.1126/science.1235249.

4. Martin, A.C., Gelbart, M., Fernandez-gonzalez, R., Kaschube, M., and Wieschaus, E.F. (2010). Integration of contractile forces during tissue invagination. 188, 735–749. 10.1083/jcb.200910099.

5. Münster, S., Jain, A., Mietke, A., Pavlopoulos, A., Grill, S.W., and Tomancak, P. (2019). Attachment of the blastoderm to the vitelline envelope affects gastrulation of insects. Nature 568, 395–399. 10.1038/s41586-019-1044-3.

6. Kunz, D., Wang, A., Chan, C.U., Pritchard, R.H., Wang, W., Gallo, F., Bradshaw, C.R., Terenzani, E., Müller, K.H., Huang, Y.Y.S., et al. (2023). Downregulation of extraembryonic tension controls body axis formation in avian embryos. Nature Communications 2023 14:1 *14*, 1–15. 10.1038/s41467-023-38988-3.

7. Nerurkar, N.L., Lee, C.H., Mahadevan, L., and Tabin, C.J. (2019). Molecular control of macroscopic forces drives formation of the vertebrate hindgut. Nature 2019 565:7740 565, 480– 484. 10.1038/s41586-018-0865-9.

8. Balasubramaniam, L., Kok, K.H.Y., Ho, V.S.Y., Gallo, F., Müller, K., and Xiong, F. (2026). Tissue spreading reorganises the extracellular matrix to establish the pre-gastrulation avian blastoderm architecture. bioRxiv, 2025.04.06.647388. 10.1101/2025.04.06.647388.

9. Yang, X., Dormann, D., Münsterberg, A.E., and Weijer, C.J. (2002). Cell Movement patterns during gastrulation in the chick are controlled by positive and negative chemotaxis mediated by FGF4 and FGF8. Dev. Cell 3, 425–437. 10.1016/S1534-5807(02)00256-3.

10. Barriga, E.H., Franze, K., Charras, G., and Mayor, R. (2018). Tissue stiffening coordinates morphogenesis by triggering collective cell migration in vivo. Nature 554, 523–527. 10.1038/nature25742.

11. Shellard, A., and Mayor, R. (2021). Collective durotaxis along a self-generated stiffness gradient in vivo. Nature 2021 600:7890 *600*, 690–694. 10.1038/s41586-021-04210-x.

12. Szabó, A., and Mayor, R. (2018). Mechanisms of neural crest migration. Annu. Rev. Genet. 52, 43–63. 10.1146/ANNUREV-GENET-120417-031559.

13. Bénazéraf, B., Francois, P., Baker, R.E., Denans, N., Little, C.D., and Pourquié, O. (2010). A random cell motility gradient downstream of FGF controls elongation of an amniote embryo. Nature 466, 248–252. 10.1038/nature09151.

14. Guillot, C., Djeffal, Y., Michaut, A., Rabe, B., and Pourquié, O. (2021). Dynamics of primitive streak regression controls the fate of neuromesodermal progenitors in the chicken embryo. Elife 10. 10.7554/ELIFE.64819.

15. Hamidi, S., Nakaya, Y., Nagai, H., Alev, C., Shibata, T., and Sheng, G. (2019). Biomechanical regulation of EMT and epithelial morphogenesis in amniote epiblast. Phys. Biol. 16. 10.1088/1478-3975/ab1048.

16. Goto, H., Kimmey, S.C., Row, R.H., Matus, D.Q., and Martin, B.L. (2017). FGF and canonical Wnt signaling cooperate to induce paraxial mesoderm from tailbud neuromesodermal progenitors through regulation of a two-step epithelial to mesenchymal transition. Development (Cambridge) 144, 1412–1421. 10.1242/dev.143578.

17. Williams, M., Burdsal, C., Periasamy, A., Lewandoski, M., and Sutherland, A. (2012). Mouse primitive streak forms in situ by initiation of epithelial to mesenchymal transition without migration of a cell population. Developmental Dynamics 241, 270–283. 10.1002/dvdy.23711.

18. Tzouanacou, E., Wegener, A., Wymeersch, F.J., Wilson, V., and Nicolas, J.F. (2009). Redefining the Progression of Lineage Segregations during Mammalian Embryogenesis by Clonal Analysis. Dev. Cell 17, 365–376. 10.1016/J.DEVCEL.2009.08.002.

19. Schoenwolf, G.C. (1977). Tail (end) bud contributions to the posterior region of the chick embryo. Journal of Experimental Zoology 201, 227–245. 10.1002/jez.1402010208.

20. Kinder, S.J., Tsang, T.E., Quinlan, G.A., Hadjantonakis, A.K., Nagy, A., and Tam, P.P.L. (1999). The orderly allocation of mesodermal cells to the extraembryonic structures and the anteroposterior axis during gastrulation of the mouse embryo. Development 126, 4691–4701. 10.1242/DEV.126.21.4691.

21. Sweetman, D., Wagstaff, L., Cooper, O., Weijer, C., and Münsterberg, A. (2008). The migration of paraxial and lateral plate mesoderm cells emerging from the late primitive streak is controlled by different Wnt signals. BMC Developmental Biology 2008 8:1 8, 63-. 10.1186/1471-213X-8-63.

22. B‘enaźeraf, B., and Pourquíe, O. (2013). Formation and Segmentation of the Vertebrate Body Axis. 10.1146/annurev-cellbio-101011-155703 29, 1–26.

23. Gouti, M., Delile, J., Stamataki, D., Wymeersch, F.J., Huang, Y., Kleinjung, J., Wilson, V., and Briscoe, J. (2017). A Gene Regulatory Network Balances Neural and Mesoderm Specification during Vertebrate Trunk Development. Dev. Cell 41, 243–261.e7. 10.1016/j.devcel.2017.04.002.

24. Oginuma, M., Moncuquet, P., Xiong, F., Karoly, E., Chal, J., Guevorkian, K., and Pourquié, O. (2017). A Gradient of Glycolytic Activity Coordinates FGF and Wnt Signaling during Elongation of the Body Axis in Amniote Embryos. Dev. Cell 40, 342–353.e10. 10.1016/j.devcel.2017.02.001.

25. Yuan, Y., Wang, X., Yan, X., He, N., Lu, X., Yang, J., Xie, X., Yuan, H., Chen, N., Liu, Y., et al. (2025). 3D reconstruction of a human Carnegie stage 9 embryo provides a snapshot of early body plan formation. Cell Stem Cell 32, 1006–1024.e5. 10.1016/J.STEM.2025.04.007.

26. Guillot, C., Djeffal, Y., Serra, M., and Pourquié, O. (2024). Control of epiblast cell fate by mechanical cues. bioRxiv, 2024.06.24.600402. 10.1101/2024.06.24.600402.

27. Attardi, A., Fulton, T., Florescu, M., Shah, G., Muresan, L., Huisken, J., van Oudenaarden, A., Steventon, B., Lenz, M.O., Lancaster, C., et al. (2018). Neuromesodermal progenitors are a conserved source of spinal cord with divergent growth dynamics. Development (Cambridge) 145. 10.1101/304543.

28. Romanos, M., Allio, G., Roussigné, M., Combres, L., Escalas, N., Soula, C., Médevielle, F., Steventon, B., Trescases, A., and Bénazéraf, B. (2021). Cell-to-cell heterogeneity in sox2 and bra expression guides progenitor motility and destiny. Elife 10. 10.7554/ELIFE.66588.

29. Xiong, F., Ma, W., Bénazéraf, B., Mahadevan, L., and Pourquié, O. (2020). Mechanical Coupling Coordinates the Co-elongation of Axial and Paraxial Tissues in Avian Embryos. Dev. Cell 55, 354–366.e5. 10.1016/j.devcel.2020.08.007.

30. Cai, A.Q., Landman, K.A., and Hughes, B.D. (2006). Modelling Directional Guidance and Motility Regulation in Cell Migration. Bulletin of Mathematical Biology 2005 68:1 68, 25–52. 10.1007/S11538-005-9028-X.

31. Zamir, E.A., Czirók, A., Cui, C., Little, C.D., and Rongish, B.J. (2006). Mesodermal cell displacements during avian gastrulation are due to both individual cell-autonomous and convective tissue movements. Proc. Natl. Acad. Sci. U. S. A. 103, 19806–19811. 10.1073/PNAS.0606100103.

32. Denans, N., Iimura, T., and Pourquié, O. (2015). Hox genes control vertebrate body elongation by collinear Wnt repression. Elife 2015. 10.7554/ELIFE.04379.

33. Iimura, T., and Pourquié, O. (2006). Collinear activation of Hoxb genes during gastrulation is linked to mesoderm cell ingression. Nature 2006 442:7102 *442*, 568–571. 10.1038/nature04838.

34. Busby, L., Nájera, G.S., and Steventon, B.J. (2024). Intrinsic and extrinsic cues time somite progenitor contribution to the vertebrate primary body axis. Elife 13. 10.7554/ELIFE.90499.

35. Lu, C., Vidigueira, J.M.N., Jie, C.C.J., Maksymiuk, A., and Xiong, F. (2024). Cell density couples tissue mechanics to control the elongation speed of the body axis. iScience 27, 110968. 10.1016/J.ISCI.2024.110968.

36. Das, D., Chatti, V., Emonet, T., and Holley, S.A. (2017). Patterned Disordered Cell Motion Ensures Vertebral Column Symmetry. Dev. Cell 42, 170–180.e5. 10.1016/J.DEVCEL.2017.06.020.

37. Lawton, A.K., Nandi, A., Stulberg, M.J., Dray, N., Sneddon, M.W., Pontius, W., Emonet, T., and Holley, S.A. (2013). Regulated tissue fluidity steers zebrafish body elongation. Development (Cambridge) 140, 573–582. 10.1242/dev.090381.

38. McLaren, S.B.P., Xue, S.-L., Ding, S., Winkel, A.K., Baldwin, O., Dwarakacherla, S., Franze, K., Hannezo, E., and Xiong, F. (2025). Differential tissue deformability underlies fluid pressure-driven shape divergence of the avian embryonic brain and spinal cord. Dev. Cell 0. 10.1016/J.DEVCEL.2025.04.010.

39. Mongera, A., Rowghanian, P., Gustafson, H.J., Shelton, E., Kealhofer, D.A., Carn, E.K., Serwane, F., Lucio, A.A., Giammona, J., and Campàs, O. (2018). A fluid-to-solid jamming transition underlies vertebrate body axis elongation. Nature 561, 401–405. 10.1038/s41586-018-0479-2.

40. Petridou, N.I., Corominas-Murtra, B., Heisenberg, C.P., and Hannezo, E. (2021). Rigidity percolation uncovers a structural basis for embryonic tissue phase transitions. Cell 184, 1914–1928.e19. 10.1016/J.CELL.2021.02.017.

41. Chan, C.U., Xiong, F., Michaut, A., Vidigueira, J.M.N., Pourquié, O., and Mahadevan, L. (2023). Direct force measurement and loading on developing tissues in intact avian embryos. Development 150. 10.1242/DEV.201054.

42. Campàs, O. (2016). A toolbox to explore the mechanics of living embryonic tissues. Preprint at Academic Press, 10.1016/j.semcdb.2016.03.011.

43. Hernandez-Rodriguez, A.R., Lan, Y., Ji, F., Mclaren, S.B.P., Vidigueira, J.M.N., Li, R., Dai, Y., Holmes, E., Moon, L.D., Balasubramaniam, L., et al. (2026). TiFM2.0 – versatile mechanical measurement and actuation in live embryos. Development (Cambridge) 153. 10.1242/DEV.204549/370619.

44. Hamburger, V., and Hamilton, H.L. (1951). A series of normal stages in the development of the chick embryo. J. Morphol. 88, 49–92. 10.1002/jmor.1050880104.

45. Psychoyos, D., and Stern, C.D. (1996). Fates and migratory routes of primitive streak cells in the chick embryo. Development 122, 1523–1534. 10.1242/DEV.122.5.1523.

46. Michaut, A. (2018). Biomechanics of anteroposterior axis elongation in the chicken embryo.

47. Marrese, M., Antonovaite, N., Nelemans, B.K.A., Smit, T.H., and Iannuzzi, D. (2019). Micro-indentation and optical coherence tomography for the mechanical characterization of embryos: Experimental setup and measurements on chicken embryos. Acta Biomater. 97, 524–534. 10.1016/j.actbio.2019.07.056.

48. Michaut, A., Mongera, A., Gupta, A., Tarazona, O.A., Serra, M., Kefala, G.M., Rigoni, P., Lee, J.G., Rivas, F., Hall, A.R., et al. (2025). Extracellular volume expansion drives vertebrate axis elongation. Current Biology 35, 843–853.e6. 10.1016/J.CUB.2024.12.051.

49. Manning, M.L. (2024). Rigidity in mechanical biological networks. Current Biology 34, R1024– R1030. 10.1016/j.cub.2024.07.014.

50. Rito, T., Libby, A.R.G., Demuth, M., Domart, M.C., Cornwall-Scoones, J., and Briscoe, J. (2024). Timely TGFβ signalling inhibition induces notochord. Nature 2024 637:8046 637, 673–682. 10.1038/s41586-024-08332-w.

51. Rifes, P., and Thorsteinsdóttir, S. (2012). Extracellular matrix assembly and 3D organization during paraxial mesoderm development in the chick embryo. Dev. Biol. 368, 370–381. 10.1016/j.ydbio.2012.06.003.

52. Cowman, M.K., Schmidt, T.A., Raghavan, P., and Stecco, A. (2015). Viscoelastic Properties of Hyaluronan in Physiological Conditions. F1000Research 2015 4:622 *4*, 622. 10.12688/f1000research.6885.1.

53. LeBaron, R.G., Zimmermann, D.R., and Ruoslahti, E. (1992). Hyaluronate binding properties of versican. Journal of Biological Chemistry 267, 10003–10010. 10.1016/S0021-9258(19)50191-0.

54. Chen, D., Du, Y., Llewellyn, J., Bonna, A., Zuo, B., Janmey, P.A., Farndale, R.W., and Wells, R.G. (2024). Versican binds collagen via its G3 domain and regulates the organization and mechanics of collagenous matrices. Journal of Biological Chemistry 300, 107968. 10.1016/j.jbc.2024.107968.

55. Bell, G.W., Yatskievych, T.A., and Antin, P.B. (2004). GEISHA, a whole-mount in situ hybridization gene expression screen in chicken embryos. Dev. Dyn. 229, 677–687. 10.1002/DVDY.10503.

56. Sudderick, Z.R., Briggs, T., Mubarak, S., Kerckvoorde, M. Van, Rodriguez, A.R.H., Panda, S.K., Riddell, J., Batho-Samblas, C., Taylor, L., McTeir, L., et al. (2026). FuChi is a cell cycle biosensor for tracking cell cycle dynamics during avian development. PLoS Biol. 24, e3004036. 10.1371/JOURNAL.PBIO.3004036.

57. Sakaue-Sawano, A., Kurokawa, H., Morimura, T., Hanyu, A., Hama, H., Osawa, H., Kashiwagi, S., Fukami, K., Miyata, T., Miyoshi, H., et al. (2008). Visualizing Spatiotemporal Dynamics of Multicellular Cell-Cycle Progression. Cell 132, 487–498. 10.1016/j.cell.2007.12.033.

58. Dubrulle, J., McGrew, M.J., and Pourquié, O. (2001). FGF Signaling Controls Somite Boundary Position and Regulates Segmentation Clock Control of Spatiotemporal Hox Gene Activation. Cell 106, 219–232. 10.1016/S0092-8674(01)00437-8.

59. Selleck, M.A.J., and Stern, C.D. (1991). Fate mapping and cell lineage analysis of Hensen’s node in the chick embryo. Development 112, 615–626. 10.1242/DEV.112.2.615.

60. Catala, M., Teillet, M.A., and Le Douarin, N.M. (1995). Organization and development of the tail bud analyzed with the quail-chick chimaera system. Mech. Dev. 51, 51–65. 10.1016/0925-4773(95)00350-A.

61. Nakaya, Y., Tarama, M., Tasaki, S., Isomura-Matoba, A., and Shibata, T. (2025). Migrating mesoderm cells self-organize into a dynamic meshwork structure during chick gastrulation. Elife 14. 10.7554/ELIFE.84749.

62. Gomez, C., Özbudak, E.M., Wunderlich, J., Baumann, D., Lewis, J., and Pourquié, O. (2008). Control of segment number in vertebrate embryos. Nature 454, 335–339. 10.1038/NATURE07020.

63. Ataca, D., Aouad, P., Constantin, C., Laszlo, C., Beleut, M., Shamseddin, M., Rajaram, R.D., Jeitziner, R., Mead, T.J., Caikovski, M., et al. (2020). The secreted protease Adamts18 links hormone action to activation of the mammary stem cell niche. Nature Communications 2020 11:1 *11*, 1571-. 10.1038/s41467-020-15357-y.

64. Regev, I., Guevorkian, K., Gupta, A., Pourquié, O., and Mahadevan, L. (2022). Rectified random cell motility as a mechanism for embryo elongation. Development (Cambridge) 149. 10.1242/DEV.199423.

65. Rozbicki, E., Chuai, M., Karjalainen, A.I., Song, F., Sang, H.M., Martin, R., Knölker, H.J., Macdonald, M.P., and Weijer, C.J. (2015). Myosin II-mediated cell shape changes and cell intercalation contribute to primitive streak formation. Nat. Cell Biol. 17, 397. 10.1038/NCB3138.

66. McGrew, M.J., Sherman, A., Lillico, S.G., Ellard, F.M., Radcliffe, P.A., Gilhooley, H.J., Mitrophanous, K.A., Cambray, N., Wilson, V., and Sang, H. (2008). Localised axial progenitor cell populations in the avian tail bud are not committed to a posterior Hox identity. Development 135, 2289–2299. 10.1242/DEV.022020.

67. Chapman, S.C., Collignon, J., Schoenwolf, G.C., and Lumsden, A. (2001). Improved Method for Chick Whole-Embryo Culture Using a Filter Paper Carrier 10.1002/1097-0177.

68. Choi, H.M.T., Beck, V.A., and Pierce, N.A. (2014). Next-Generation in Situ Hybridization Chain Reaction: Higher Gain, Lower Cost, Greater Durability. ACS Nano 8, 4284. 10.1021/NN405717P.

69. Koser, D.E., Thompson, A.J., Foster, S.K., Dwivedy, A., Pillai, E.K., Sheridan, G.K., Svoboda, H., Viana, M., Costa, L.D.F., Guck, J., et al. (2016). Mechanosensing is critical for axon growth in the developing brain. Nature Neuroscience 2016 19:12 *19*, 1592–1598. 10.1038/nn.4394.

70. Christ, A.F., Franze, K., Gautier, H., Moshayedi, P., Fawcett, J., Franklin, R.J.M., Karadottir, R.T., and Guck, J. (2010). Mechanical difference between white and gray matter in the rat cerebellum measured by scanning force microscopy. J. Biomech. 43, 2986–2992. 10.1016/J.JBIOMECH.2010.07.002.

71. Hertz, H. (1882). Ueber die Berührung fester elastischer Körper. Journal fur die Reine und Angewandte Mathematik 1882, 156–171. 10.1515/CRLL.1882.92.156/MACHINEREADABLECITATION/RIS.

72. Dobin, A., Davis, C.A., Schlesinger, F., Drenkow, J., Zaleski, C., Jha, S., Batut, P., Chaisson, M., and Gingeras, T.R. (2013). STAR: ultrafast universal RNA-seq aligner. Bioinformatics 29, 15–21. 10.1093/BIOINFORMATICS/BTS635.

73. Patro, R., Duggal, G., Love, M.I., Irizarry, R.A., and Kingsford, C. (2017). Salmon provides fast and bias-aware quantification of transcript expression. Nature Methods 2017 14:4 *14*, 417–419. 10.1038/nmeth.4197.

74. Soneson, C., Love, M.I., and Robinson, M.D. (2016). Differential analyses for RNA-seq: transcript-level estimates improve gene-level inferences. F1000Research 2016 4:1521 *4*, 1521. 10.12688/f1000research.7563.2.

75. Love, M.I., Huber, W., and Anders, S. (2014). Moderated estimation of fold change and dispersion for RNA-seq data with DESeq2. Genome Biology 2014 15:12 *15*, 550-. 10.1186/S13059-014-0550-8.

76. Zhu, A., Ibrahim, J.G., and Love, M.I. (2019). Heavy-tailed prior distributions for sequence count data: removing the noise and preserving large differences. Bioinformatics 35, 2084–2092. 10.1093/BIOINFORMATICS/BTY895.

77. Hao, Y., Stuart, T., Kowalski, M.H., Choudhary, S., Hoffman, P., Hartman, A., Srivastava, A., Molla, G., Madad, S., Fernandez-Granda, C., et al. (2023). Dictionary learning for integrative, multimodal, and massively scalable single-cell analysis. Nat. Biotechnol. 42, 293. 10.1038/S41587-023-01767-Y.

78. Stringer, C., Wang, T., Michaelos, M., and Pachitariu, M. (2020). Cellpose: a generalist algorithm for cellular segmentation. Nature Methods 2020 18:1 18, 100–106. 10.1038/s41592-020-01018-x.

79. Preibisch, S., Saalfeld, S., and Tomancak, P. (2009). Globally optimal stitching of tiled 3D microscopic image acquisitions. Bioinformatics 25, 1463–1465. 10.1093/BIOINFORMATICS/BTP184.

80. Pachitariu, M., Rariden, M., and Stringer, C. (2025). Cellpose-SAM: superhuman generalization for cellular segmentation. bioRxiv, 2025.04.28.651001. 10.1101/2025.04.28.651001.

81. Ershov, D., Phan, M.S., Pylvänäinen, J.W., Rigaud, S.U., Le Blanc, L., Charles-Orszag, A., Conway, J.R.W., Laine, R.F., Roy, N.H., Bonazzi, D., et al. (2022). TrackMate 7: integrating state-of-the-art segmentation algorithms into tracking pipelines. Nature Methods 2022 19:7 19, 829– 832. 10.1038/s41592-022-01507-1.

82. Tarantino, N., Tinevez, J.Y., Crowell, E.F., Boisson, B., Henriques, R., Mhlanga, M., Agou, F., Israël, A., and Laplantine, E. (2014). TNF and IL-1 exhibit distinct ubiquitin requirements for inducing NEMO–IKK supramolecular structures. Journal of Cell Biology 204, 231–245. 10.1083/JCB.201307172.

83. Trivedi, V., Choi, H.M.T., Fraser, S.E., and Pierce, N.A. (2018). Multidimensional quantitative analysis of mRNA expression within intact vertebrate embryos. Development 145, dev156869. 10.1242/DEV.156869.

