## Supplemental Files 1-4 for "A tissue stiffness gradient patterns progenitor movements of the posterior body axis": Hernandez_et_al_Supplementary_File1.pdf

### Supplmentary file 1: Human CS9 embryo data, increasing gradient.

*correspondence: fx220@cam.ac.uk


Here we present all identified genes with an increasing gradient of expression, from anterior to posterior, in Human CS9 embryo data. The graphs below show the spatial distribution of neural (green), somites (yellow), presomitic mesoderm (PSM, blue) and neuromesodermal prgenitors (NMP, red). The x axis is the relative position is z, from anterior to posterior in the tissue. The y axis represents mean expression (log-normalised). Genes are listed by steepness of expression gradient.

Tissue reference for expression maps

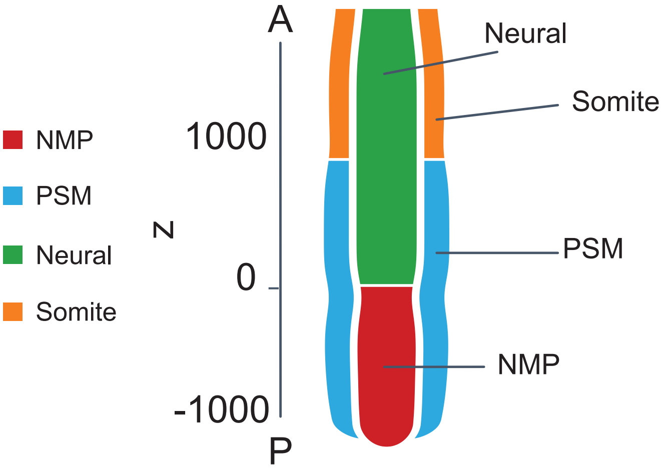

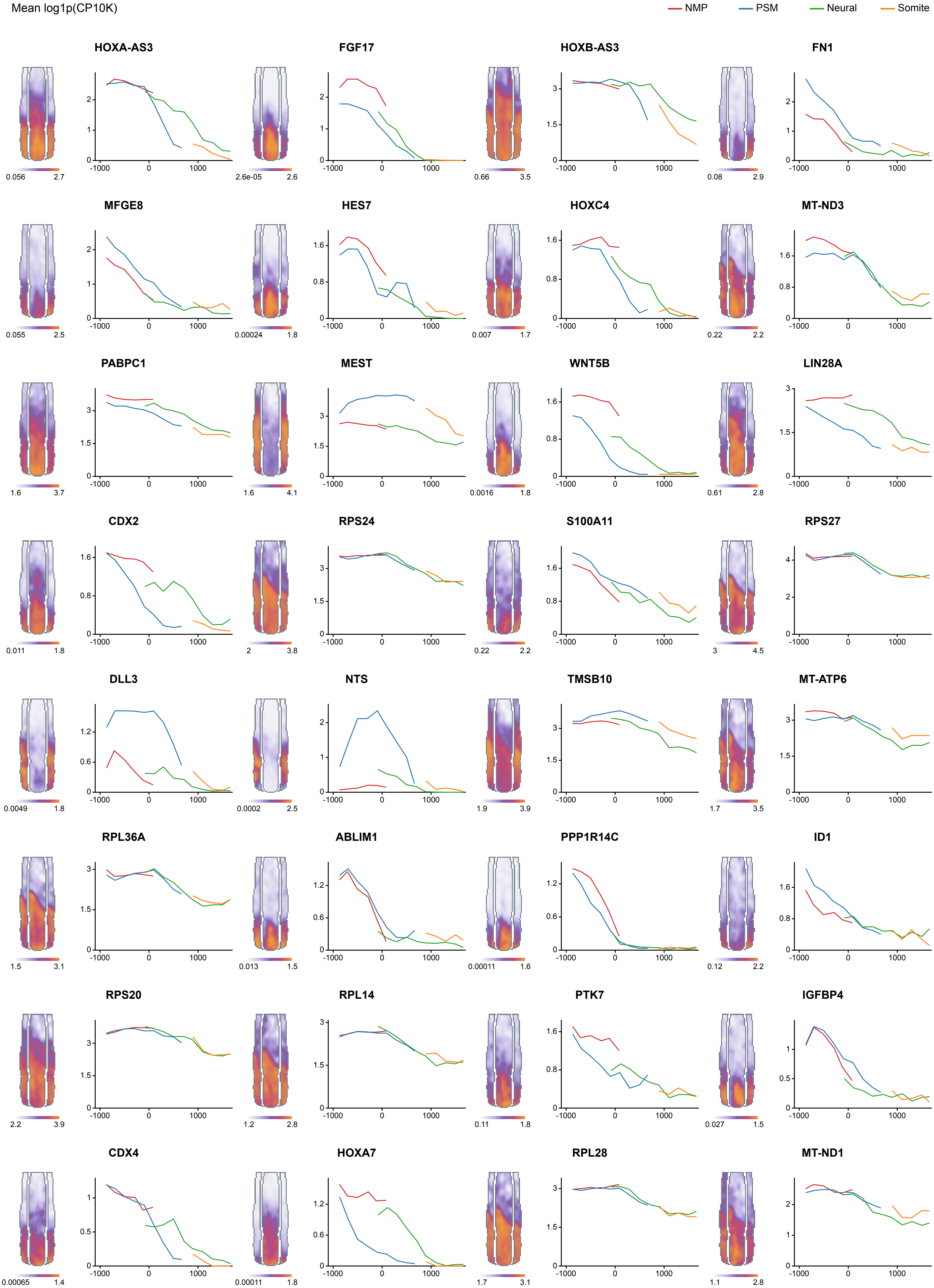

Mean log1p(CP10K)
NMP
PSM
Neural
Somite

HOXA-AS3
0.056 2.7
0 1 2
-1000 0 1000

FGF17
2.6e-05 2.6
0 1 2
-1000 0 1000

HOXB-AS3
0.66 3.5
0 1.5 3
-1000 0 1000

FN1
0.08 2.9
0 1 2
-1000 0 1000

MFGE8
0.055 2.5
0 1 2
-1000 0 1000

HES7
0.00024 1.8
0 0.8 1.6
-1000 0 1000

HOXC4
0.007 1.7
0 0.8 1.6
-1000 0 1000

MT-ND3
0.22 2.2
0 0.8 1.6
-1000 0 1000

PABPC1
1.6 3.7
0 1.5 3
-1000 0 1000

MEST
1.6 4.1
0 1.5 3
-1000 0 1000

WNT5B
0.0016 1.8
0 0.8 1.6
-1000 0 1000

LIN28A
0.61 2.8
0 1.5 3
-1000 0 1000

CDX2
0.011 1.8
0 0.8 1.6
-1000 0 1000

RPS24
2 3.8
0 1.5 3
-1000 0 1000

S100A11
0.22 2.2
0 0.8 1.6
-1000 0 1000

RPS27
3 4.5
0 2 4
-1000 0 1000

DLL3
0.0049 1.8
0 0.6 1.2
-1000 0 1000

NTS
0.0002 2.5
0 1 2
-1000 0 1000

TMSB10
1.9 3.9
0 1.5 3
-1000 0 1000

MT-ATP6
1.7 3.5
0 1.5 3
-1000 0 1000

RPL36A
1.5 3.1
0 1.5 3
-1000 0 1000

ABLIM1
0.013 1.5
0 0.6 1.2
-1000 0 1000

PPP1R14C
0.00011 1.6
0 0.6 1.2
-1000 0 1000

ID1
0.12 2.2
0 0.8 1.6
-1000 0 1000

RPS20
2.2 3.9
0 1.5 3
-1000 0 1000

RPL14
1.2 2.8
0 1.5 3
-1000 0 1000

PTK7
0.11 1.8
0 0.8 1.6
-1000 0 1000

IGFBP4
0.027 1.5
0 0.5 1
-1000 0 1000

CDX4
0.00065 1.4
0 0.5 1
-1000 0 1000

HOXA7
0.00011 1.8
0 0.6 1.2
-1000 0 1000

RPL28
1.7 3.1
0 1.5 3
-1000 0 1000

MT-ND1
1.1 2.8
0 1 2
-1000 0 1000

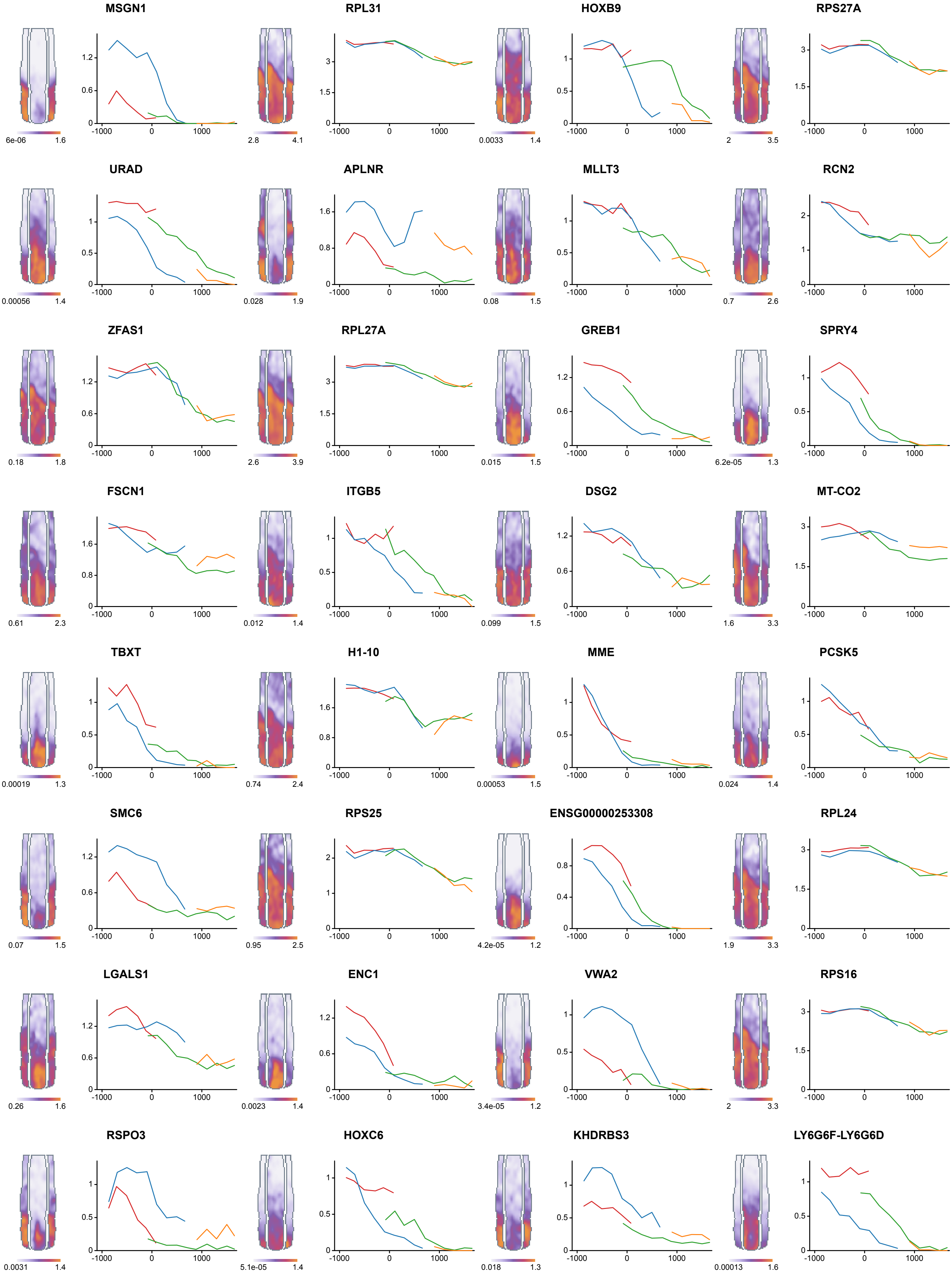

MSGN1
1.2 0.6 0
-1000 0 1000
6e-06 1.6
RPL31
3 1.5 0
-1000 0 1000
2.8 4.1
HOXB9
1 0.5 0
-1000 0 1000
0.0033 1.4
RPS27A
3 1.5 0
-1000 0 1000
2 3.5
URAD
1 0.5 0
-1000 0 1000
0.00056 1.4
APLNR
1.6 0.8 0
-1000 0 1000
0.028 1.9
MLLT3
1 0.5 0
-1000 0 1000
0.08 1.5
RCN2
2 1 0
-1000 0 1000
0.7 2.6
ZFAS1
1.2 0.6 0
-1000 0 1000
0.18 1.8
RPL27A
3 1.5 0
-1000 0 1000
2.6 3.9
GREB1
1.2 0.6 0
-1000 0 1000
0.015 1.5
SPRY4
1 0.5 0
-1000 0 1000
6.2e-05 1.3
FSCN1
1.6 0.8 0
-1000 0 1000
0.61 2.3
ITGB5
1 0.5 0
-1000 0 1000
0.012 1.4
DSG2
1.2 0.6 0
-1000 0 1000
0.099 1.5
MT-CO2
3 1.5 0
-1000 0 1000
1.6 3.3
TBXT
1 0.5 0
-1000 0 1000
0.00019 1.3
H1-10
1.6 0.8 0
-1000 0 1000
0.74 2.4
MME
1 0.5 0
-1000 0 1000
0.00053 1.5
PCSK5
1 0.5 0
-1000 0 1000
0.024 1.4
SMC6
1.2 0.6 0
-1000 0 1000
0.07 1.5
RPS25
2 1 0
-1000 0 1000
0.95 2.5
ENSG00000253308
0.8 0.4 0
-1000 0 1000
4.2e-05 1.2
RPL24
3 1.5 0
-1000 0 1000
1.9 3.3
LGALS1
1.2 0.6 0
-1000 0 1000
0.26 1.6
ENC1
1.2 0.6 0
-1000 0 1000
0.0023 1.4
VWA2
1 0.5 0
-1000 0 1000
3.4e-05 1.2
RPS16
3 1.5 0
-1000 0 1000
2 3.3
RSPO3
1 0.5 0
-1000 0 1000
0.0031 1.4
HOXC6
1 0.5 0
-1000 0 1000
5.1e-05 1.4
KHDRBS3
1 0.5 0
-1000 0 1000
0.018 1.3
LY6G6F-LY6G6D
1 0.5 0
-1000 0 1000
0.00013 1.6

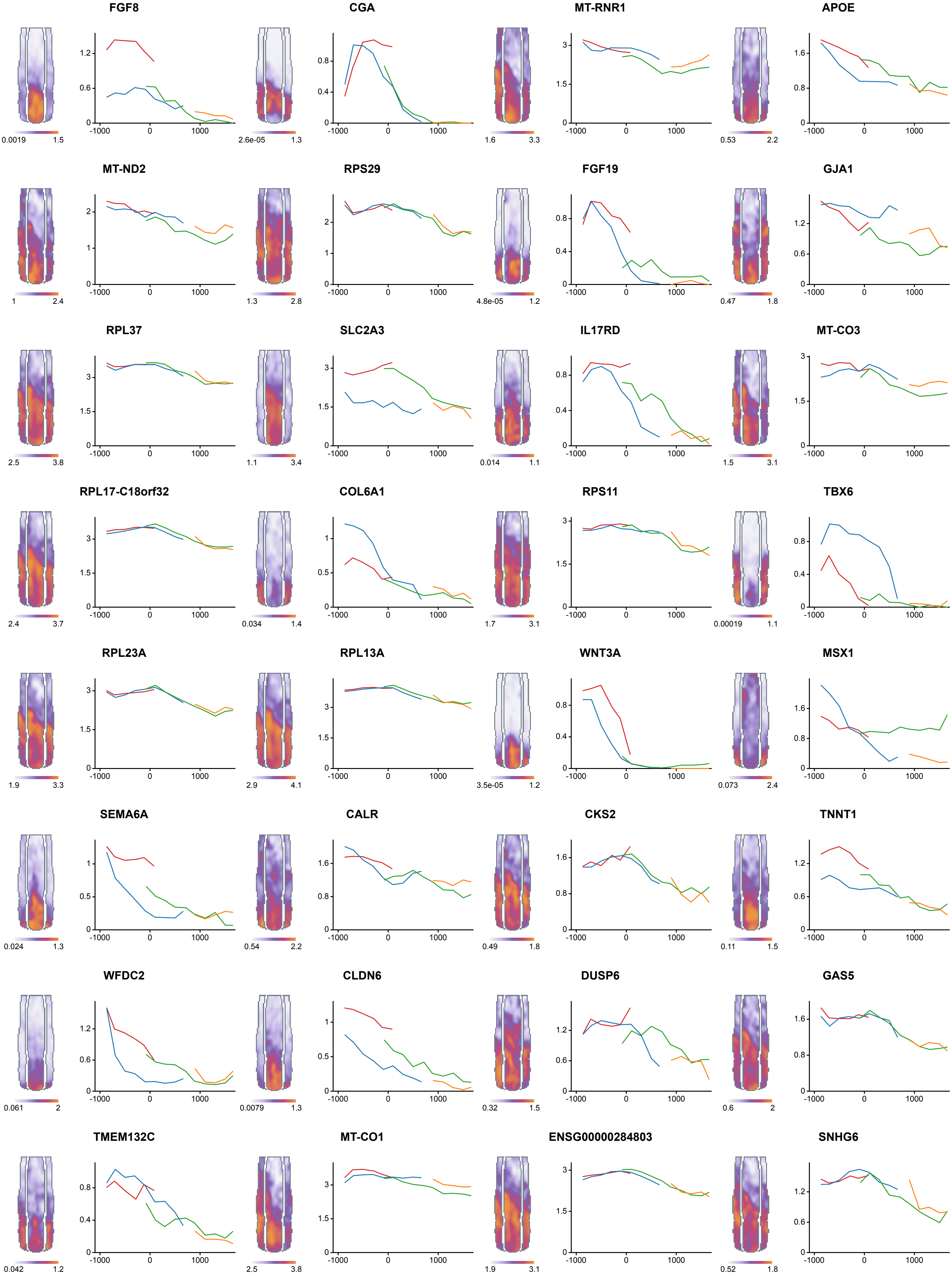

FGF8
1.2
0.6
0
-1000 0 1000
0.0019 1.5
CGA
0.8
0.4
0
-1000 0 1000
2.6e-05 1.3
MT-RNR1
3
1.5
0
-1000 0 1000
1.6 3.3
APOE
1.6
0.8
0
-1000 0 1000
0.53 2.2
MT-ND2
2
1
0
-1000 0 1000
1 2.4
RPS29
2
1
0
-1000 0 1000
1.3 2.8
FGF19
0.8
0.4
0
-1000 0 1000
4.8e-05 1.2
GJA1
1.2
0.6
0
-1000 0 1000
0.47 1.8
RPL37
3
1.5
0
-1000 0 1000
2.5 3.8
SLC2A3
3
1.5
0
-1000 0 1000
1.1 3.4
IL17RD
0.8
0.4
0
-1000 0 1000
0.014 1.1
MT-CO3
3
1.5
0
-1000 0 1000
1.5 3.1
RPL17-C18orf32
3
1.5
0
-1000 0 1000
2.4 3.7
COL6A1
1
0.5
0
-1000 0 1000
0.034 1.4
RPS11
3
1.5
0
-1000 0 1000
1.7 3.1
TBX6
0.8
0.4
0
-1000 0 1000
0.00019 1.1
RPL23A
3
1.5
0
-1000 0 1000
1.9 3.3
RPL13A
3
1.5
0
-1000 0 1000
2.9 4.1
WNT3A
0.8
0.4
0
-1000 0 1000
3.5e-05 1.2
MSX1
1.6
0.8
0
-1000 0 1000
0.073 2.4
SEMA6A
1
0.5
0
-1000 0 1000
0.024 1.3
CALR
1.6
0.8
0
-1000 0 1000
0.54 2.2
CKS2
1.6
0.8
0
-1000 0 1000
0.49 1.8
TNNT1
1.2
0.6
0
-1000 0 1000
0.11 1.5
WFDC2
1.2
0.6
0
-1000 0 1000
0.061 2
CLDN6
1
0.5
0
-1000 0 1000
0.0079 1.3
DUSP6
1.2
0.6
0
-1000 0 1000
0.32 1.5
GAS5
1.6
0.8
0
-1000 0 1000
0.6 2
TMEM132C
0.8
0.4
0
-1000 0 1000
0.042 1.2
MT-CO1
3
1.5
0
-1000 0 1000
2.5 3.8
ENSG00000284803
3
1.5
0
-1000 0 1000
1.9 3.1
SNHG6
1.2
0.6
0
-1000 0 1000
0.52 1.8

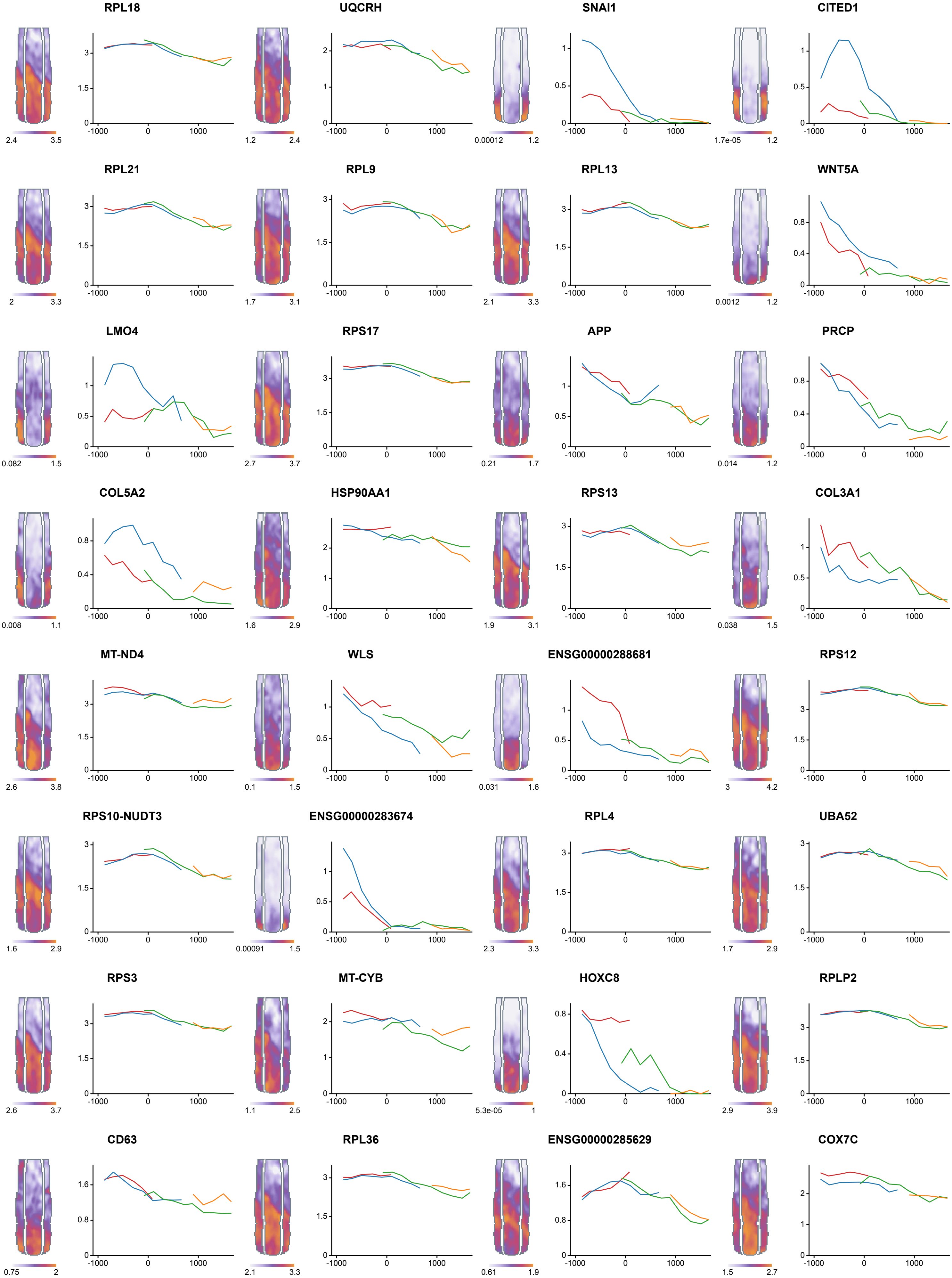

RPL18
3
1.5
0
-1000 0 1000
2.4 3.5
UQCRH
2
1
0
-1000 0 1000
1.2 2.4
SNAI1
1
0.5
0
-1000 0 1000
0.00012 1.2
CITED1
1
0.5
0
-1000 0 1000
1.7e-05 1.2
RPL21
3
1.5
0
-1000 0 1000
2 3.3
RPL9
3
1.5
0
-1000 0 1000
1.7 3.1
RPL13
3
1.5
0
-1000 0 1000
2.1 3.3
WNT5A
0.8
0.4
0
-1000 0 1000
0.0012 1.2
LMO4
1
0.5
0
-1000 0 1000
0.082 1.5
RPS17
3
1.5
0
-1000 0 1000
2.7 3.7
APP
1
0.5
0
-1000 0 1000
0.21 1.7
PRCP
0.8
0.4
0
-1000 0 1000
0.014 1.2
COL5A2
0.8
0.4
0
-1000 0 1000
0.008 1.1
HSP90AA1
2
1
0
-1000 0 1000
1.6 2.9
RPS13
3
1.5
0
-1000 0 1000
1.9 3.1
COL3A1
1
0.5
0
-1000 0 1000
0.038 1.5
MT-ND4
3
1.5
0
-1000 0 1000
2.6 3.8
WLS
1
0.5
0
-1000 0 1000
0.1 1.5
ENSG00000288681
1
0.5
0
-1000 0 1000
0.031 1.6
RPS12
3
1.5
0
-1000 0 1000
3 4.2
RPS10-NUDT3
3
1.5
0
-1000 0 1000
1.6 2.9
ENSG00000283674
1
0.5
0
-1000 0 1000
0.00091 1.5
RPL4
3
1.5
0
-1000 0 1000
2.3 3.3
UBA52
3
1.5
0
-1000 0 1000
1.7 2.9
RPS3
3
1.5
0
-1000 0 1000
2.6 3.7
MT-CYB
2
1
0
-1000 0 1000
1.1 2.5
HOXC8
0.8
0.4
0
-1000 0 1000
5.3e-05 1
RPLP2
3
1.5
0
-1000 0 1000
2.9 3.9
CD63
1.6
0.8
0
-1000 0 1000
0.75 2
RPL36
3
1.5
0
-1000 0 1000
2.1 3.3
ENSG00000285629
1.6
0.8
0
-1000 0 1000
0.61 1.9
COX7C
2
1
0
-1000 0 1000
1.5 2.7

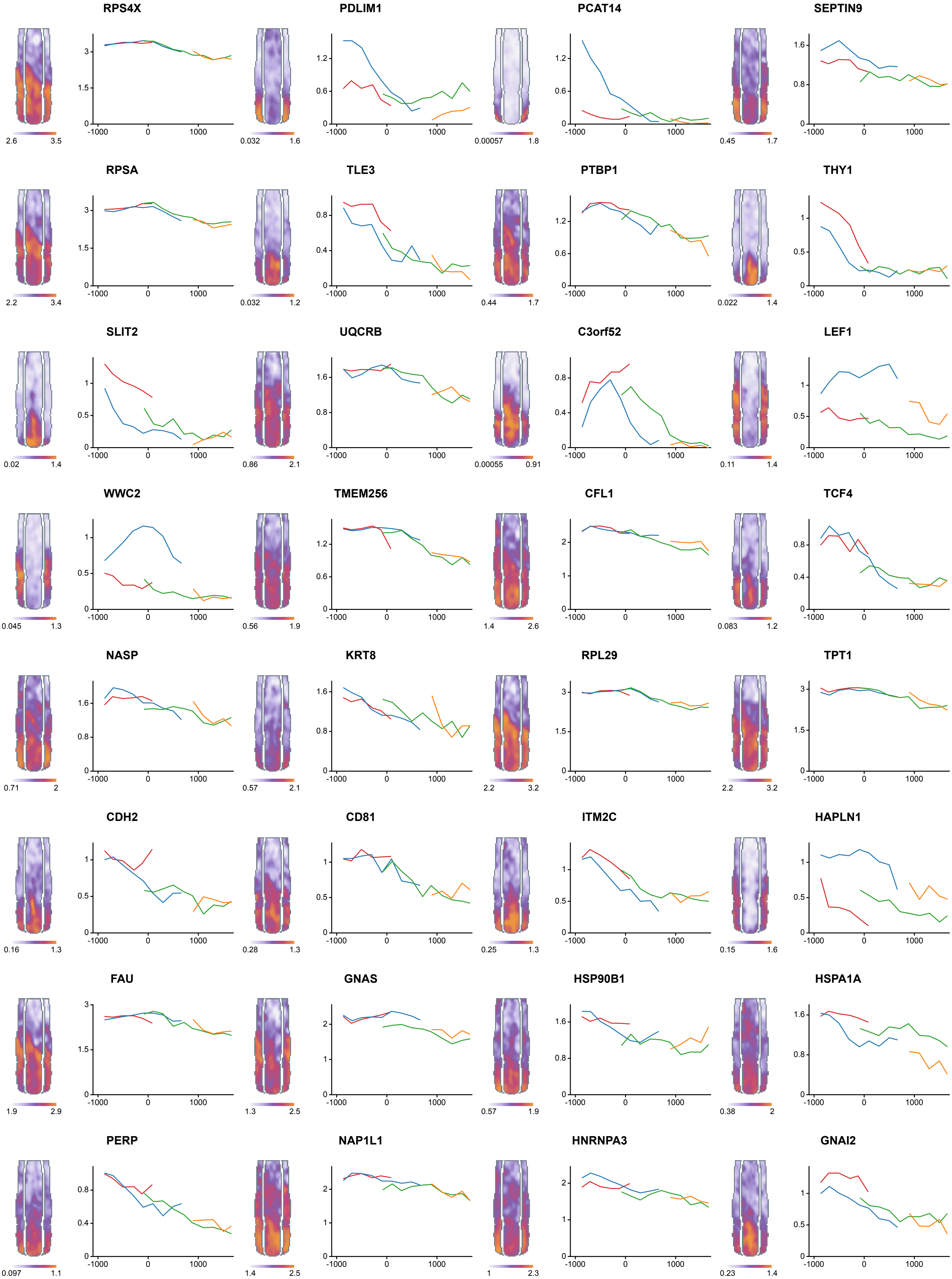

RPS4X
3
1.5
0
-1000 0 1000
2.6 3.5
PDLIM1
1.2
0.6
0
-1000 0 1000
0.032 1.6
PCAT14
1.2
0.6
0
-1000 0 1000
0.00057 1.8
SEPTIN9
1.6
0.8
0
-1000 0 1000
0.45 1.7
RPSA
3
1.5
0
-1000 0 1000
2.2 3.4
TLE3
0.8
0.4
0
-1000 0 1000
0.032 1.2
PTBP1
1.2
0.6
0
-1000 0 1000
0.44 1.7
THY1
1
0.5
0
-1000 0 1000
0.022 1.4
SLIT2
1
0.5
0
-1000 0 1000
0.02 1.4
UQCRB
1.6
0.8
0
-1000 0 1000
0.86 2.1
C3orf52
0.8
0.4
0
-1000 0 1000
0.00055 0.91
LEF1
1
0.5
0
-1000 0 1000
0.11 1.4
WWC2
1
0.5
0
-1000 0 1000
0.045 1.3
TMEM256
1.2
0.6
0
-1000 0 1000
0.56 1.9
CFL1
2
1
0
-1000 0 1000
1.4 2.6
TCF4
0.8
0.4
0
-1000 0 1000
0.083 1.2
NASP
1.6
0.8
0
-1000 0 1000
0.71 2
KRT8
1.6
0.8
0
-1000 0 1000
0.57 2.1
RPL29
3
1.5
0
-1000 0 1000
2.2 3.2
TPT1
3
1.5
0
-1000 0 1000
2.2 3.2
CDH2
1
0.5
0
-1000 0 1000
0.16 1.3
CD81
1
0.5
0
-1000 0 1000
0.28 1.3
ITM2C
1
0.5
0
-1000 0 1000
0.25 1.3
HAPLN1
1
0.5
0
-1000 0 1000
0.15 1.6
FAU
3
1.5
0
-1000 0 1000
1.9 2.9
GNAS
2
1
0
-1000 0 1000
1.3 2.5
HSP90B1
1.6
0.8
0
-1000 0 1000
0.57 1.9
HSPA1A
1.6
0.8
0
-1000 0 1000
0.38 2
PERP
0.8
0.4
0
-1000 0 1000
0.097 1.1
NAP1L1
2
1
0
-1000 0 1000
1.4 2.5
HNRNPA3
2
1
0
-1000 0 1000
1 2.3
GNAI2
1
0.5
0
-1000 0 1000
0.23 1.4

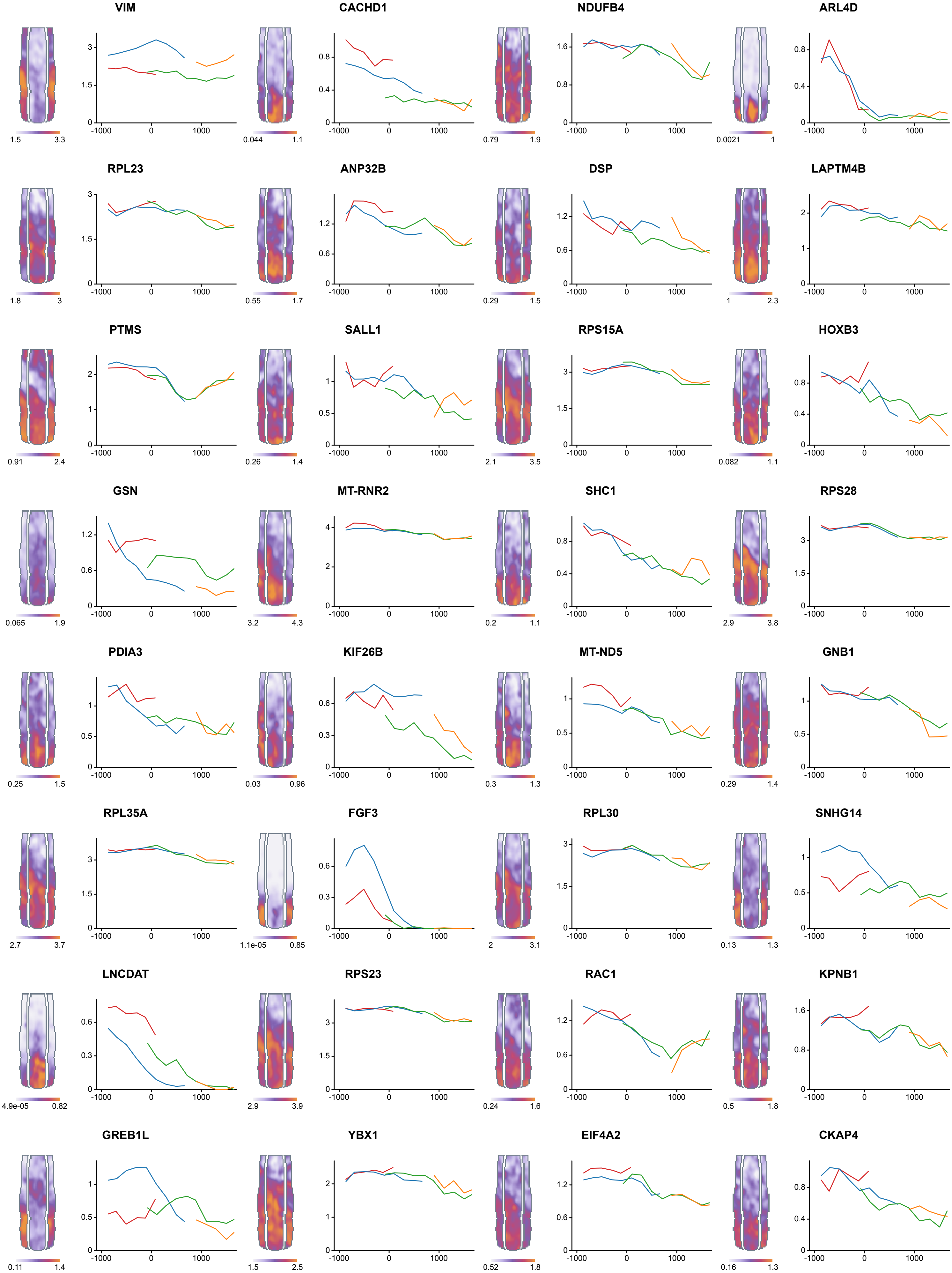

VIM
3
1.5
0
-1000 0 1000
1.5 3.3
CACHD1
0.8
0.4
0
-1000 0 1000
0.044 1.1
NDUFB4
1.6
0.8
0
-1000 0 1000
0.79 1.9
ARL4D
0.8
0.4
0
-1000 0 1000
0.0021 1
RPL23
3
1.5
0
-1000 0 1000
1.8 3
ANP32B
1.2
0.6
0
-1000 0 1000
0.55 1.7
DSP
1.2
0.6
0
-1000 0 1000
0.29 1.5
LAPTM4B
2
1
0
-1000 0 1000
1 2.3
PTMS
2
1
0
-1000 0 1000
0.91 2.4
SALL1
1
0.5
0
-1000 0 1000
0.26 1.4
RPS15A
3
1.5
0
-1000 0 1000
2.1 3.5
HOXB3
0.8
0.4
0
-1000 0 1000
0.082 1.1
GSN
1.2
0.6
0
-1000 0 1000
0.065 1.9
MT-RNR2
4
2
0
-1000 0 1000
3.2 4.3
SHC1
0.8
0.4
0
-1000 0 1000
0.2 1.1
RPS28
3
1.5
0
-1000 0 1000
2.9 3.8
PDIA3
1
0.5
0
-1000 0 1000
0.25 1.5
KIF26B
0.6
0.3
0
-1000 0 1000
0.03 0.96
MT-ND5
1
0.5
0
-1000 0 1000
0.3 1.3
GNB1
1
0.5
0
-1000 0 1000
0.29 1.4
RPL35A
3
1.5
0
-1000 0 1000
2.7 3.7
FGF3
0.6
0.3
0
-1000 0 1000
1.1e-05 0.85
RPL30
3
1.5
0
-1000 0 1000
2 3.1
SNHG14
1
0.5
0
-1000 0 1000
0.13 1.3
LNCDAT
0.6
0.3
0
-1000 0 1000
4.9e-05 0.82
RPS23
3
1.5
0
-1000 0 1000
2.9 3.9
RAC1
1.2
0.6
0
-1000 0 1000
0.24 1.6
KPNB1
1.6
0.8
0
-1000 0 1000
0.5 1.8
GREB1L
1
0.5
0
-1000 0 1000
0.11 1.4
YBX1
2
1
0
-1000 0 1000
1.5 2.5
EIF4A2
1.2
0.6
0
-1000 0 1000
0.52 1.8
CKAP4
0.8
0.4
0
-1000 0 1000
0.16 1.3

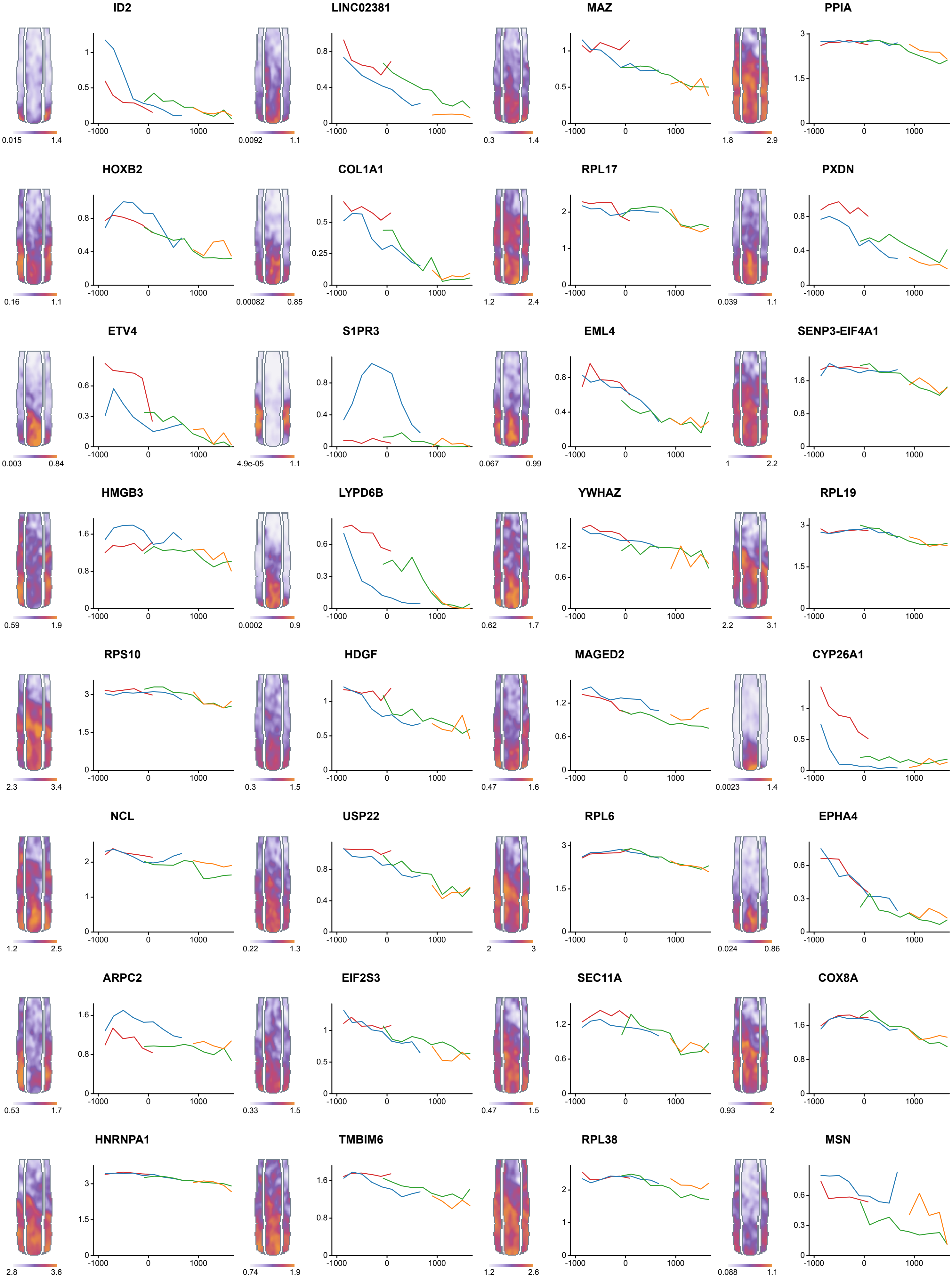

ID2
1
0.5
0
-1000 0 1000
0.015 1.4

LINC02381
0.8
0.4
0
-1000 0 1000
0.0092 1.1

MAZ
1
0.5
0
-1000 0 1000
0.3 1.4

PPIA
3
1.5
0
-1000 0 1000
1.8 2.9

HOXB2
0.8
0.4
0
-1000 0 1000
0.16 1.1

COL1A1
0.5
0.25
0
-1000 0 1000
0.00082 0.85

RPL17
2
1
0
-1000 0 1000
1.2 2.4

PXDN
0.8
0.4
0
-1000 0 1000
0.039 1.1

ETV4
0.6
0.3
0
-1000 0 1000
0.003 0.84

S1PR3
0.8
0.4
0
-1000 0 1000
4.9e-05 1.1

EML4
0.8
0.4
0
-1000 0 1000
0.067 0.99

SENP3-EIF4A1
1.6
0.8
0
-1000 0 1000
1 2.2

HMGB3
1.6
0.8
0
-1000 0 1000
0.59 1.9

LYPD6B
0.6
0.3
0
-1000 0 1000
0.0002 0.9

YWHAZ
1.2
0.6
0
-1000 0 1000
0.62 1.7

RPL19
3
1.5
0
-1000 0 1000
2.2 3.1

RPS10
3
1.5
0
-1000 0 1000
2.3 3.4

HDGF
1
0.5
0
-1000 0 1000
0.3 1.5

MAGED2
1.2
0.6
0
-1000 0 1000
0.47 1.6

CYP26A1
1
0.5
0
-1000 0 1000
0.0023 1.4

NCL
2
1
0
-1000 0 1000
1.2 2.5

USP22
0.8
0.4
0
-1000 0 1000
0.22 1.3

RPL6
3
1.5
0
-1000 0 1000
2 3

EPHA4
0.6
0.3
0
-1000 0 1000
0.024 0.86

ARPC2
1.6
0.8
0
-1000 0 1000
0.53 1.7

EIF2S3
1
0.5
0
-1000 0 1000
0.33 1.5

SEC11A
1.2
0.6
0
-1000 0 1000
0.47 1.5

COX8A
1.6
0.8
0
-1000 0 1000
0.93 2

HNRNPA1
3
1.5
0
-1000 0 1000
2.8 3.6

TMBIM6
1.6
0.8
0
-1000 0 1000
0.74 1.9

RPL38
2
1
0
-1000 0 1000
1.2 2.6

MSN
0.6
0.3
0
-1000 0 1000
0.088 1.1

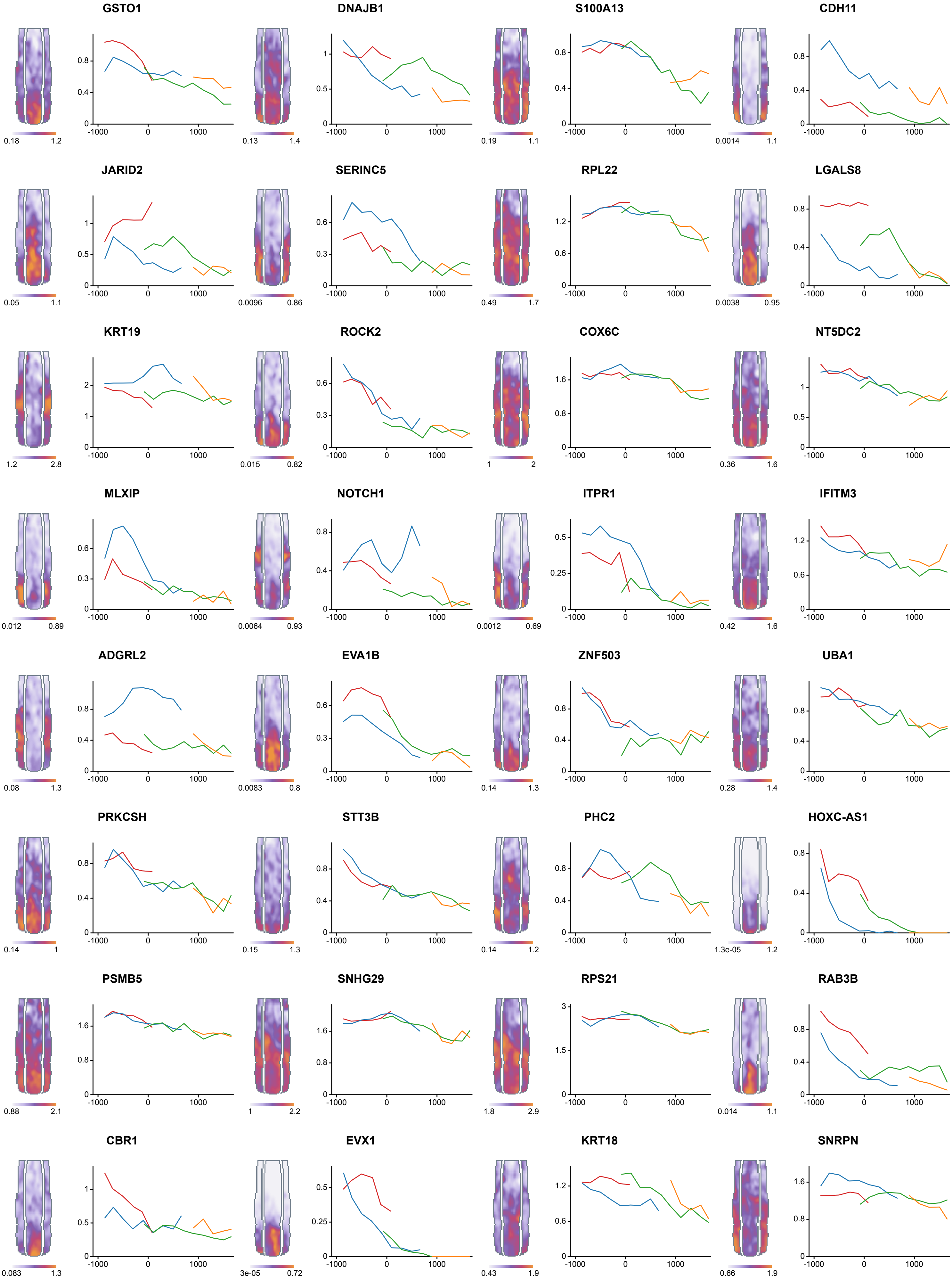

GSTO1
0.8
0.4
0
-1000 0 1000
0.18 1.2
DNAJB1
1
0.5
0
-1000 0 1000
0.13 1.4
S100A13
0.8
0.4
0
-1000 0 1000
0.19 1.1
CDH11
0.8
0.4
0
-1000 0 1000
0.0014 1.1
JARID2
1
0.5
0
-1000 0 1000
0.05 1.1
SERINC5
0.6
0.3
0
-1000 0 1000
0.0096 0.86
RPL22
1.2
0.6
0
-1000 0 1000
0.49 1.7
LGALS8
0.8
0.4
0
-1000 0 1000
0.0038 0.95
KRT19
2
1
0
-1000 0 1000
1.2 2.8
ROCK2
0.6
0.3
0
-1000 0 1000
0.015 0.82
COX6C
1.6
0.8
0
-1000 0 1000
1 2
NT5DC2
1
0.5
0
-1000 0 1000
0.36 1.6
MLXIP
0.6
0.3
0
-1000 0 1000
0.012 0.89
NOTCH1
0.8
0.4
0
-1000 0 1000
0.0064 0.93
ITPR1
0.5
0.25
0
-1000 0 1000
0.0012 0.69
IFITM3
1.2
0.6
0
-1000 0 1000
0.42 1.6
ADGRL2
0.8
0.4
0
-1000 0 1000
0.08 1.3
EVA1B
0.6
0.3
0
-1000 0 1000
0.0083 0.8
ZNF503
0.8
0.4
0
-1000 0 1000
0.14 1.3
UBA1
0.8
0.4
0
-1000 0 1000
0.28 1.4
PRKCSH
0.8
0.4
0
-1000 0 1000
0.14 1
STT3B
0.8
0.4
0
-1000 0 1000
0.15 1.3
PHC2
0.8
0.4
0
-1000 0 1000
0.14 1.2
HOXC-AS1
0.8
0.4
0
-1000 0 1000
1.3e-05 1.2
PSMB5
1.6
0.8
0
-1000 0 1000
0.88 2.1
SNHG29
1.6
0.8
0
-1000 0 1000
1 2.2
RPS21
3
1.5
0
-1000 0 1000
1.8 2.9
RAB3B
0.8
0.4
0
-1000 0 1000
0.014 1.1
CBR1
1
0.5
0
-1000 0 1000
0.083 1.3
EVX1
0.5
0.25
0
-1000 0 1000
3e-05 0.72
KRT18
1.2
0.6
0
-1000 0 1000
0.43 1.9
SNRPN
1.6
0.8
0
-1000 0 1000
0.66 1.9

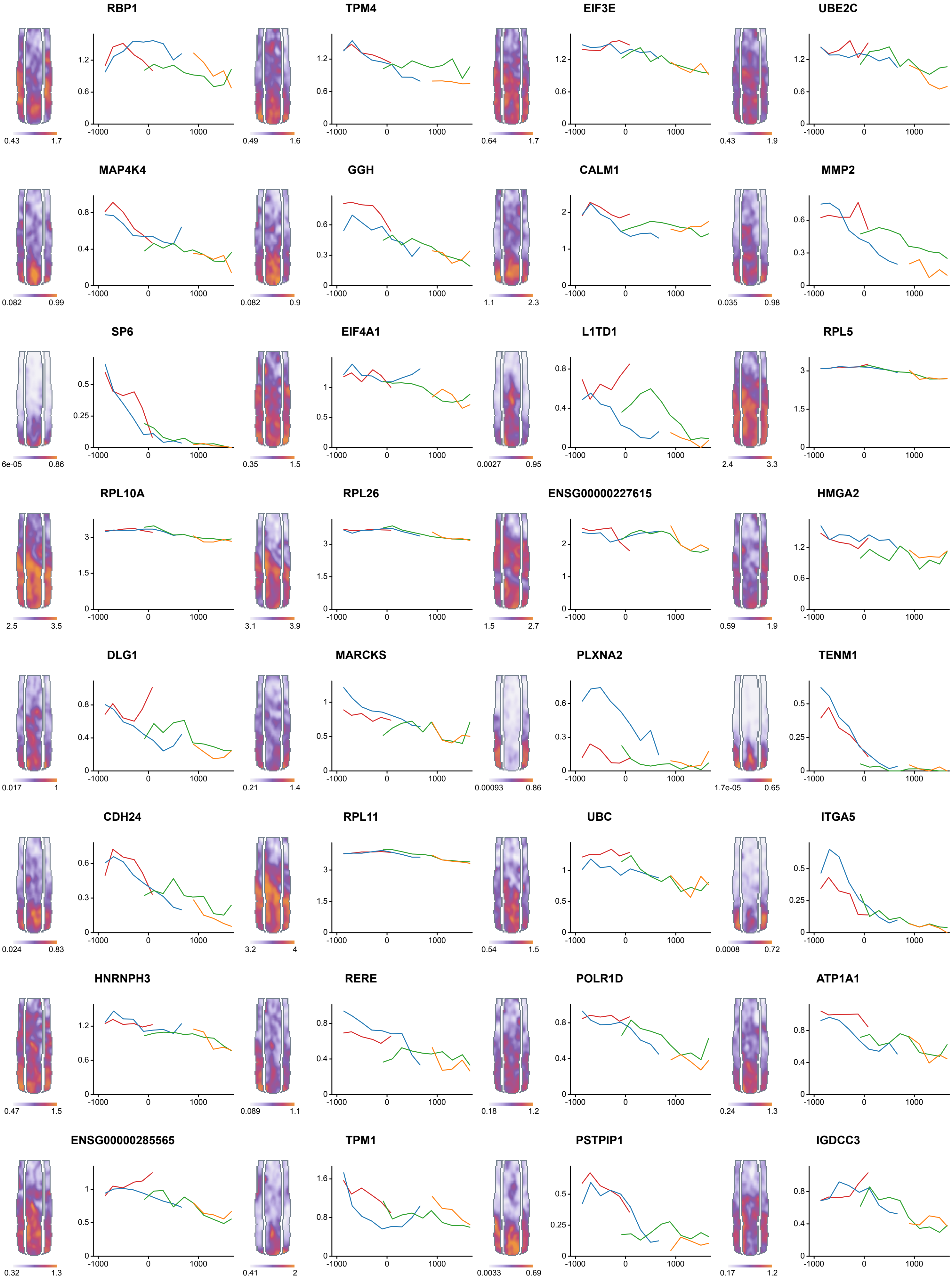

RBP1
0 0.6 1.2
-1000 0 1000
0.43 1.7
TPM4
0 0.6 1.2
-1000 0 1000
0.49 1.6
EIF3E
0 0.6 1.2
-1000 0 1000
0.64 1.7
UBE2C
0 0.6 1.2
-1000 0 1000
0.43 1.9
MAP4K4
0 0.4 0.8
-1000 0 1000
0.082 0.99
GGH
0 0.3 0.6
-1000 0 1000
0.082 0.9
CALM1
0 1 2
-1000 0 1000
1.1 2.3
MMP2
0 0.3 0.6
-1000 0 1000
0.035 0.98
SP6
0 0.25 0.5
-1000 0 1000
6e-05 0.86
EIF4A1
0 0.5 1
-1000 0 1000
0.35 1.5
L1TD1
0 0.4 0.8
-1000 0 1000
0.0027 0.95
RPL5
0 1.5 3
-1000 0 1000
2.4 3.3
RPL10A
0 1.5 3
-1000 0 1000
2.5 3.5
RPL26
0 1.5 3
-1000 0 1000
3.1 3.9
ENSG00000227615
0 1 2
-1000 0 1000
1.5 2.7
HMGA2
0 0.6 1.2
-1000 0 1000
0.59 1.9
DLG1
0 0.4 0.8
-1000 0 1000
0.017 1
MARCKS
0 0.5 1
-1000 0 1000
0.21 1.4
PLXNA2
0 0.3 0.6
-1000 0 1000
0.00093 0.86
TENM1
0 0.25 0.5
-1000 0 1000
1.7e-05 0.65
CDH24
0 0.3 0.6
-1000 0 1000
0.024 0.83
RPL11
0 1.5 3
-1000 0 1000
3.2 4
UBC
0 0.5 1
-1000 0 1000
0.54 1.5
ITGA5
0 0.25 0.5
-1000 0 1000
0.0008 0.72
HNRNPH3
0 0.6 1.2
-1000 0 1000
0.47 1.5
RERE
0 0.4 0.8
-1000 0 1000
0.089 1.1
POLR1D
0 0.4 0.8
-1000 0 1000
0.18 1.2
ATP1A1
0 0.4 0.8
-1000 0 1000
0.24 1.3
ENSG00000285565
0 0.5 1
-1000 0 1000
0.32 1.3
TPM1
0 0.8 1.6
-1000 0 1000
0.41 2
PSTPIP1
0 0.25 0.5
-1000 0 1000
0.0033 0.69
IGDCC3
0 0.4 0.8
-1000 0 1000
0.17 1.2

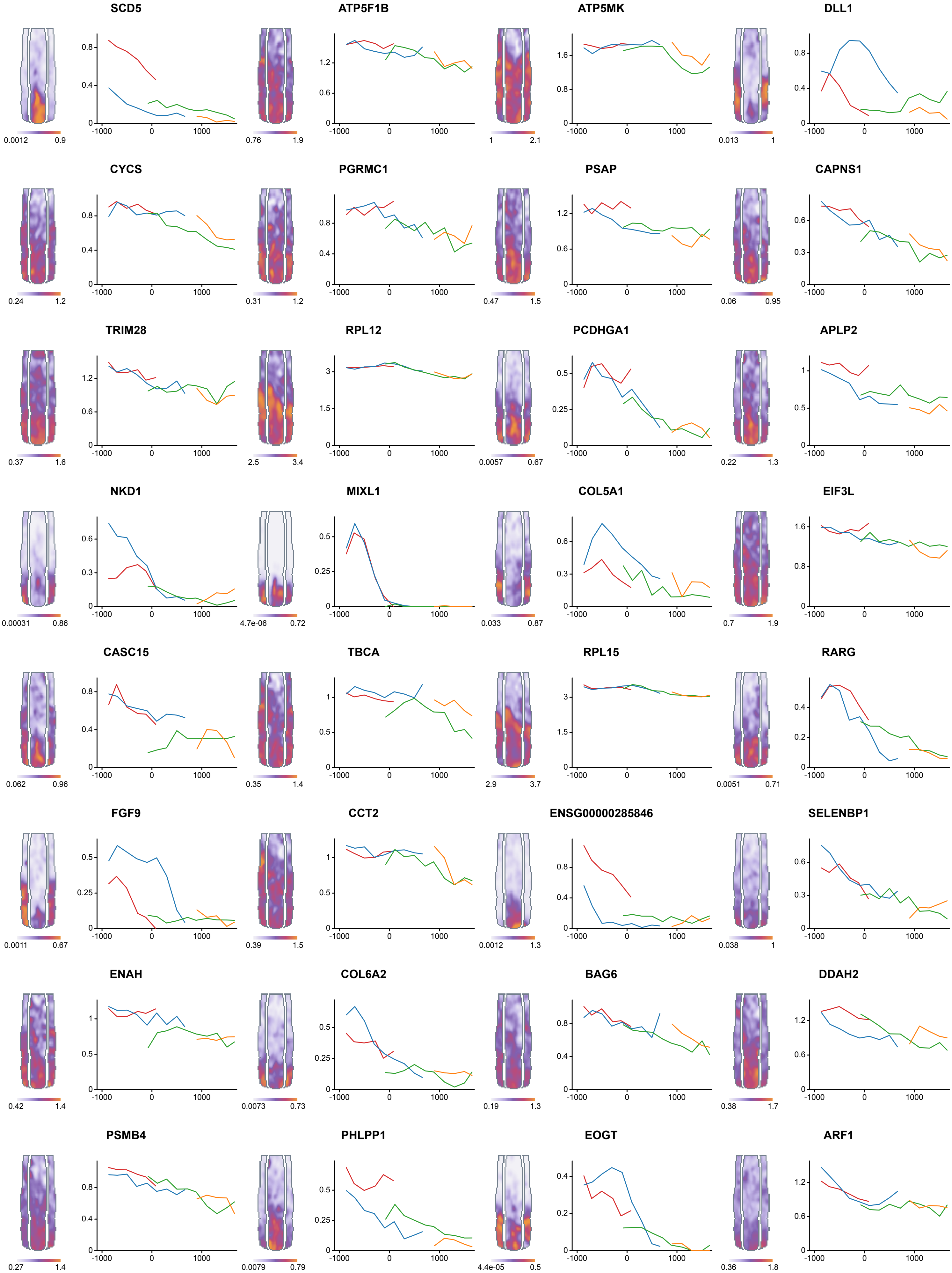


SCD5
0.8
0.4
0
-1000 0 1000
0.0012 0.9

ATP5F1B
1.2
0.6
0
-1000 0 1000
0.76 1.9

ATP5MK
1.6
0.8
0
-1000 0 1000
1 2.1

DLL1
0.8
0.4
0
-1000 0 1000
0.013 1

CYCS
0.8
0.4
0
-1000 0 1000
0.24 1.2

PGRMC1
0.8
0.4
0
-1000 0 1000
0.31 1.2

PSAP
1.2
0.6
0
-1000 0 1000
0.47 1.5

CAPNS1
0.6
0.3
0
-1000 0 1000
0.06 0.95

TRIM28
1.2
0.6
0
-1000 0 1000
0.37 1.6

RPL12
3
1.5
0
-1000 0 1000
2.5 3.4

PCDHGA1
0.5
0.25
0
-1000 0 1000
0.0057 0.67

APLP2
1
0.5
0
-1000 0 1000
0.22 1.3

NKD1
0.6
0.3
0
-1000 0 1000
0.00031 0.86

MIXL1
0.5
0.25
0
-1000 0 1000
4.7e-06 0.72

COL5A1
0.6
0.3
0
-1000 0 1000
0.033 0.87

EIF3L
1.6
0.8
0
-1000 0 1000
0.7 1.9

CASC15
0.8
0.4
0
-1000 0 1000
0.062 0.96

TBCA
1
0.5
0
-1000 0 1000
0.35 1.4

RPL15
3
1.5
0
-1000 0 1000
2.9 3.7

RARG
0.4
0.2
0
-1000 0 1000
0.0051 0.71

FGF9
0.5
0.25
0
-1000 0 1000
0.0011 0.67

CCT2
1
0.5
0
-1000 0 1000
0.39 1.5

ENSG00000285846
0.8
0.4
0
-1000 0 1000
0.0012 1.3

SELENBP1
0.6
0.3
0
-1000 0 1000
0.038 1

ENAH
1
0.5
0
-1000 0 1000
0.42 1.4

COL6A2
0.5
0.25
0
-1000 0 1000
0.0073 0.73

BAG6
0.8
0.4
0
-1000 0 1000
0.19 1.3

DDAH2
1.2
0.6
0
-1000 0 1000
0.38 1.7

PSMB4
0.8
0.4
0
-1000 0 1000
0.27 1.4

PHLPP1
0.5
0.25
0
-1000 0 1000
0.0079 0.79

EOGT
0.4
0.2
0
-1000 0 1000
4.4e-05 0.5

ARF1
1.2
0.6
0
-1000 0 1000
0.36 1.8

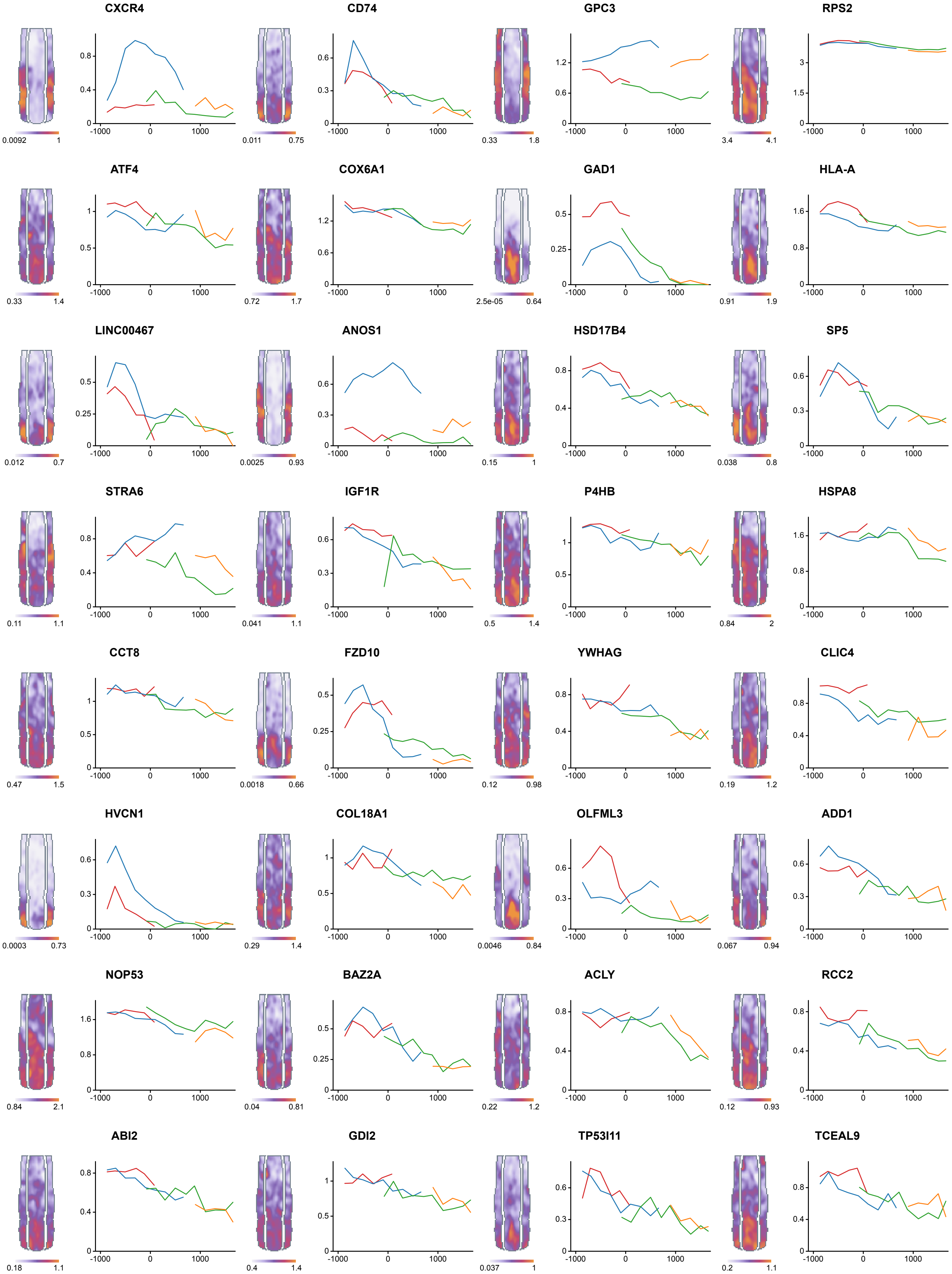

CXCR4
0.0092 1
0 0.4 0.8
-1000 0 1000
CD74
0.011 0.75
0 0.3 0.6
-1000 0 1000
GPC3
0.33 1.8
0 0.6 1.2
-1000 0 1000
RPS2
3.4 4.1
0 1.5 3
-1000 0 1000
ATF4
0.33 1.4
0 0.5 1
-1000 0 1000
COX6A1
0.72 1.7
0 0.6 1.2
-1000 0 1000
GAD1
2.5e-05 0.64
0 0.25 0.5
-1000 0 1000
HLA-A
0.91 1.9
0 0.8 1.6
-1000 0 1000
LINC00467
0.012 0.7
0 0.25 0.5
-1000 0 1000
ANOS1
0.0025 0.93
0 0.3 0.6
-1000 0 1000
HSD17B4
0.15 1
0 0.4 0.8
-1000 0 1000
SP5
0.038 0.8
0 0.3 0.6
-1000 0 1000
STRA6
0.11 1.1
0 0.4 0.8
-1000 0 1000
IGF1R
0.041 1.1
0 0.3 0.6
-1000 0 1000
P4HB
0.5 1.4
0 0.5 1
-1000 0 1000
HSPA8
0.84 2
0 0.8 1.6
-1000 0 1000
CCT8
0.47 1.5
0 0.5 1
-1000 0 1000
FZD10
0.0018 0.66
0 0.25 0.5
-1000 0 1000
YWHAG
0.12 0.98
0 0.4 0.8
-1000 0 1000
CLIC4
0.19 1.2
0 0.4 0.8
-1000 0 1000
HVCN1
0.0003 0.73
0 0.3 0.6
-1000 0 1000
COL18A1
0.29 1.4
0 0.5 1
-1000 0 1000
OLFML3
0.0046 0.84
0 0.3 0.6
-1000 0 1000
ADD1
0.067 0.94
0 0.3 0.6
-1000 0 1000
NOP53
0.84 2.1
0 0.8 1.6
-1000 0 1000
BAZ2A
0.04 0.81
0 0.25 0.5
-1000 0 1000
ACLY
0.22 1.2
0 0.4 0.8
-1000 0 1000
RCC2
0.12 0.93
0 0.4 0.8
-1000 0 1000
ABI2
0.18 1.1
0 0.4 0.8
-1000 0 1000
GDI2
0.4 1.4
0 0.5 1
-1000 0 1000
TP53I11
0.037 1
0 0.3 0.6
-1000 0 1000
TCEAL9
0.2 1.1
0 0.4 0.8
-1000 0 1000

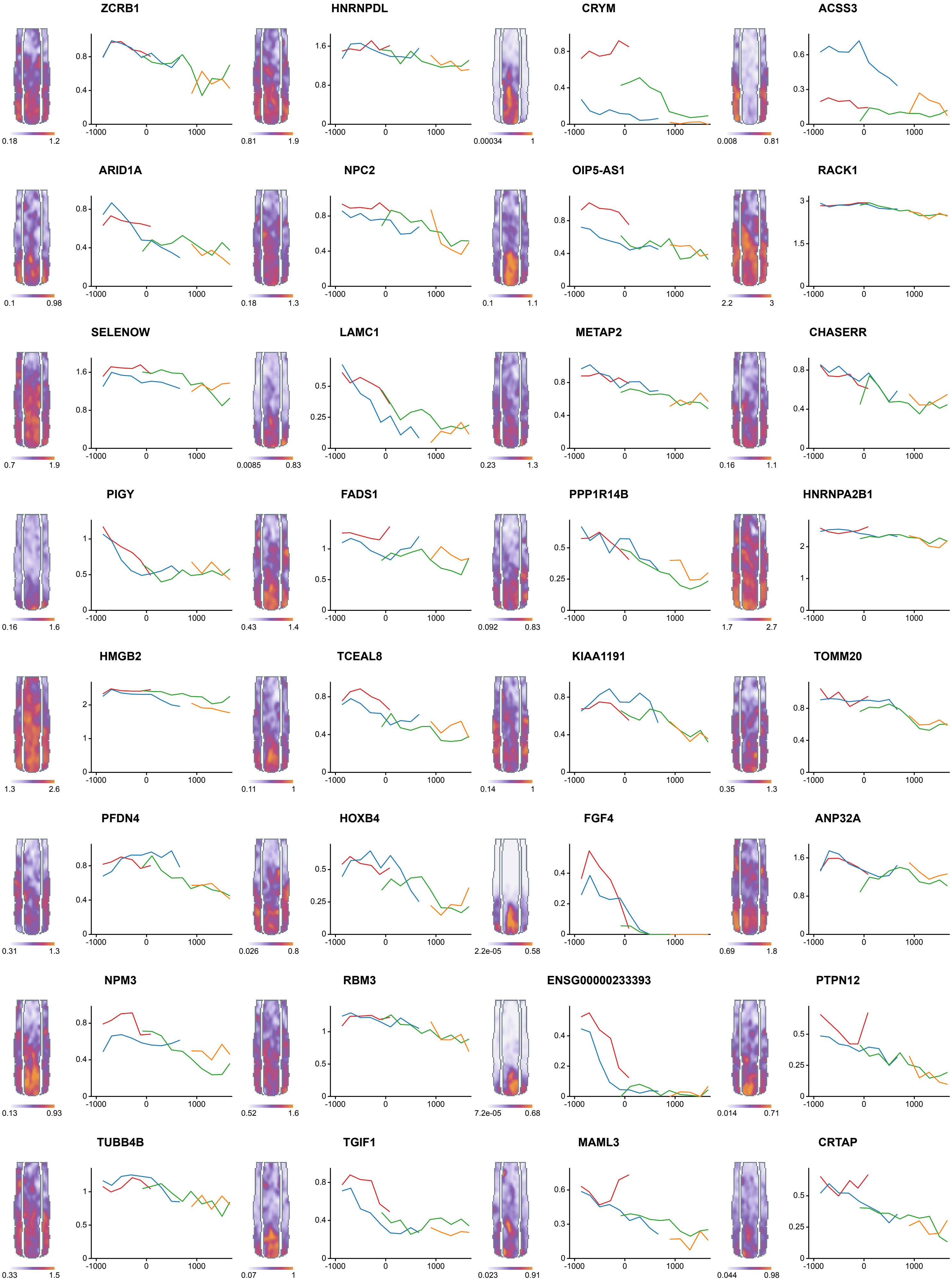

ZCRB1
0.8 0.4 0
-1000 0 1000
0.18 1.2
HNRNPDL
1.6 0.8 0
-1000 0 1000
0.81 1.9
CRYM
0.8 0.4 0
-1000 0 1000
0.00034 1
ACSS3
0.6 0.3 0
-1000 0 1000
0.008 0.81
ARID1A
0.8 0.4 0
-1000 0 1000
0.1 0.98
NPC2
0.8 0.4 0
-1000 0 1000
0.18 1.3
OIP5-AS1
0.8 0.4 0
-1000 0 1000
0.1 1.1
RACK1
3 1.5 0
-1000 0 1000
2.2 3
SELENOW
1.6 0.8 0
-1000 0 1000
0.7 1.9
LAMC1
0.5 0.25 0
-1000 0 1000
0.0085 0.83
METAP2
0.8 0.4 0
-1000 0 1000
0.23 1.3
CHASERR
0.8 0.4 0
-1000 0 1000
0.16 1.1
PIGY
1 0.5 0
-1000 0 1000
0.16 1.6
FADS1
1 0.5 0
-1000 0 1000
0.43 1.4
PPP1R14B
0.5 0.25 0
-1000 0 1000
0.092 0.83
HNRNPA2B1
2 1 0
-1000 0 1000
1.7 2.7
HMGB2
2 1 0
-1000 0 1000
1.3 2.6
TCEAL8
0.8 0.4 0
-1000 0 1000
0.11 1
KIAA1191
0.8 0.4 0
-1000 0 1000
0.14 1
TOMM20
0.8 0.4 0
-1000 0 1000
0.35 1.3
PFDN4
0.8 0.4 0
-1000 0 1000
0.31 1.3
HOXB4
0.5 0.25 0
-1000 0 1000
0.026 0.8
FGF4
0.4 0.2 0
-1000 0 1000
2.2e-05 0.58
ANP32A
1.6 0.8 0
-1000 0 1000
0.69 1.8
NPM3
0.8 0.4 0
-1000 0 1000
0.13 0.93
RBM3
1 0.5 0
-1000 0 1000
0.52 1.6
ENSG00000233393
0.4 0.2 0
-1000 0 1000
7.2e-05 0.68
PTPN12
0.5 0.25 0
-1000 0 1000
0.014 0.71
TUBB4B
1 0.5 0
-1000 0 1000
0.33 1.5
TGIF1
0.8 0.4 0
-1000 0 1000
0.07 1
MAML3
0.6 0.3 0
-1000 0 1000
0.023 0.91
CRTAP
0.5 0.25 0
-1000 0 1000
0.044 0.98

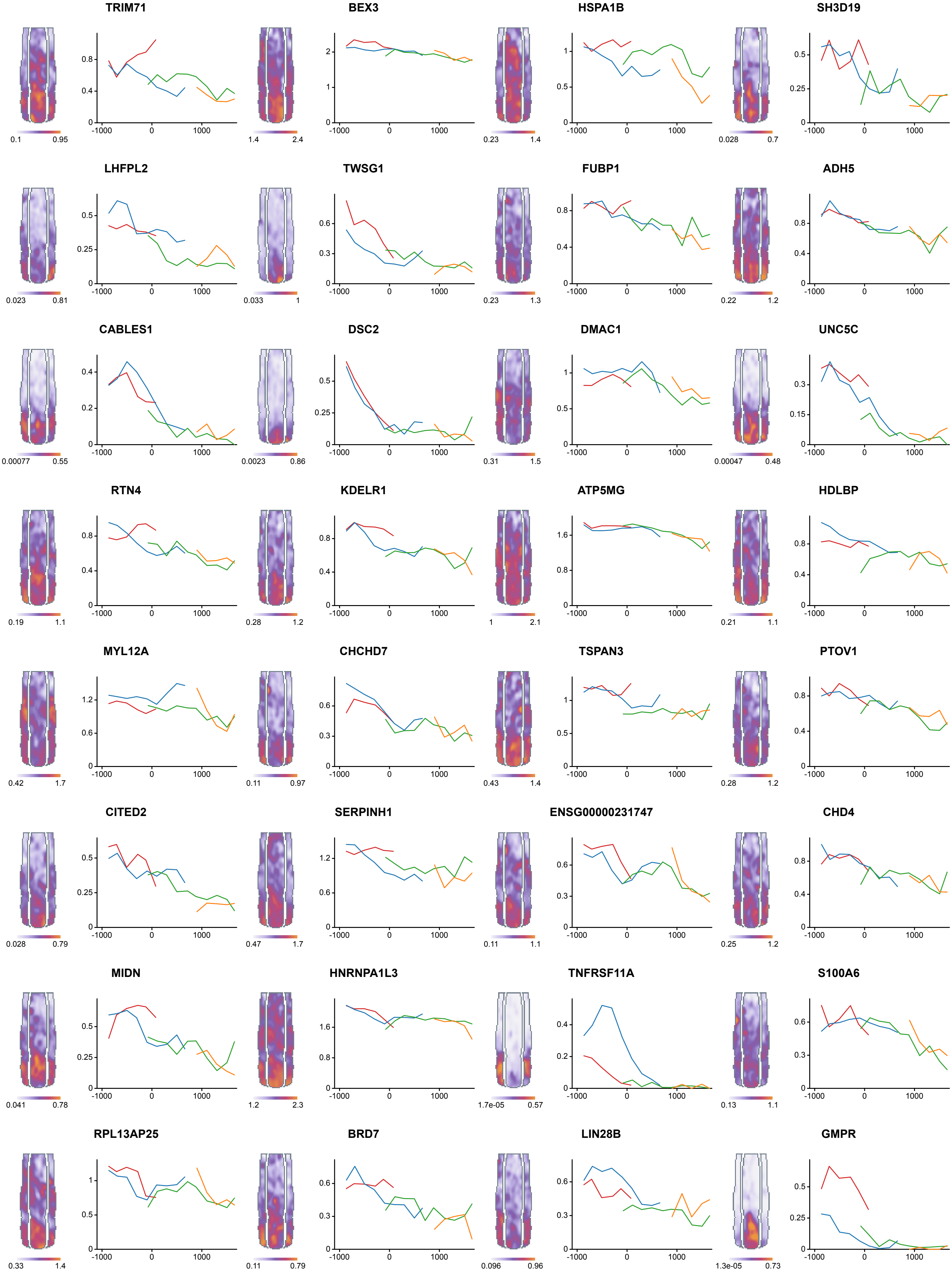

TRIM71
0.8 0.4 0
-1000 0 1000
0.1 0.95
BEX3
2 1 0
-1000 0 1000
1.4 2.4
HSPA1B
1 0.5 0
-1000 0 1000
0.23 1.4
SH3D19
0.5 0.25 0
-1000 0 1000
0.028 0.7
LHFPL2
0.5 0.25 0
-1000 0 1000
0.023 0.81
TWSG1
0.6 0.3 0
-1000 0 1000
0.033 1
FUBP1
0.8 0.4 0
-1000 0 1000
0.23 1.3
ADH5
0.8 0.4 0
-1000 0 1000
0.22 1.2
CABLES1
0.4 0.2 0
-1000 0 1000
0.00077 0.55
DSC2
0.5 0.25 0
-1000 0 1000
0.0023 0.86
DMAC1
1 0.5 0
-1000 0 1000
0.31 1.5
UNC5C
0.3 0.15 0
-1000 0 1000
0.00047 0.48
RTN4
0.8 0.4 0
-1000 0 1000
0.19 1.1
KDELR1
0.8 0.4 0
-1000 0 1000
0.28 1.2
ATP5MG
1.6 0.8 0
-1000 0 1000
1 2.1
HDLBP
0.8 0.4 0
-1000 0 1000
0.21 1.1
MYL12A
1.2 0.6 0
-1000 0 1000
0.42 1.7
CHCHD7
0.6 0.3 0
-1000 0 1000
0.11 0.97
TSPAN3
1 0.5 0
-1000 0 1000
0.43 1.4
PTOV1
0.8 0.4 0
-1000 0 1000
0.28 1.2
CITED2
0.5 0.25 0
-1000 0 1000
0.028 0.79
SERPINH1
1.2 0.6 0
-1000 0 1000
0.47 1.7
ENSG00000231747
0.6 0.3 0
-1000 0 1000
0.11 1.1
CHD4
0.8 0.4 0
-1000 0 1000
0.25 1.2
MIDN
0.5 0.25 0
-1000 0 1000
0.041 0.78
HNRNPA1L3
1.6 0.8 0
-1000 0 1000
1.2 2.3
TNFRSF11A
0.4 0.2 0
-1000 0 1000
1.7e-05 0.57
S100A6
0.6 0.3 0
-1000 0 1000
0.13 1.1
RPL13AP25
1 0.5 0
-1000 0 1000
0.33 1.4
BRD7
0.6 0.3 0
-1000 0 1000
0.11 0.79
LIN28B
0.6 0.3 0
-1000 0 1000
0.096 0.96
GMPR
0.5 0.25 0
-1000 0 1000
1.3e-05 0.73

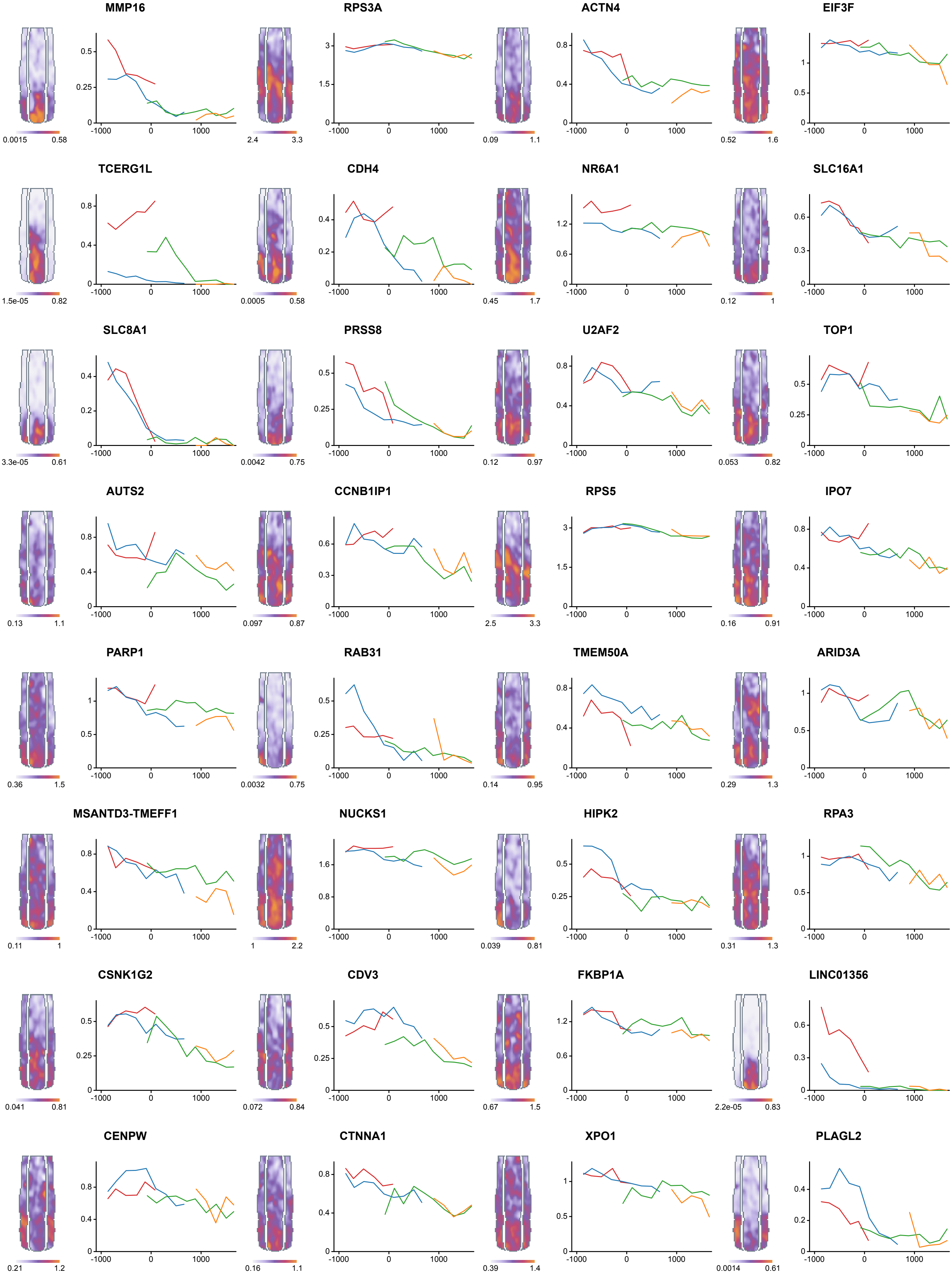

MMP16
0.5 0.25 0
-1000 0 1000
0.0015 0.58
RPS3A
3 1.5 0
-1000 0 1000
2.4 3.3
ACTN4
0.8 0.4 0
-1000 0 1000
0.09 1.1
EIF3F
1 0.5 0
-1000 0 1000
0.52 1.6
TCERG1L
0.8 0.4 0
-1000 0 1000
1.5e-05 0.82
CDH4
0.4 0.2 0
-1000 0 1000
0.0005 0.58
NR6A1
1.2 0.6 0
-1000 0 1000
0.45 1.7
SLC16A1
0.6 0.3 0
-1000 0 1000
0.12 1
SLC8A1
0.4 0.2 0
-1000 0 1000
3.3e-05 0.61
PRSS8
0.5 0.25 0
-1000 0 1000
0.0042 0.75
U2AF2
0.8 0.4 0
-1000 0 1000
0.12 0.97
TOP1
0.5 0.25 0
-1000 0 1000
0.053 0.82
AUTS2
0.8 0.4 0
-1000 0 1000
0.13 1.1
CCNB1IP1
0.6 0.3 0
-1000 0 1000
0.097 0.87
RPS5
3 1.5 0
-1000 0 1000
2.5 3.3
IPO7
0.8 0.4 0
-1000 0 1000
0.16 0.91
PARP1
1 0.5 0
-1000 0 1000
0.36 1.5
RAB31
0.5 0.25 0
-1000 0 1000
0.0032 0.75
TMEM50A
0.8 0.4 0
-1000 0 1000
0.14 0.95
ARID3A
1 0.5 0
-1000 0 1000
0.29 1.3
MSANTD3-TMEFF1
0.8 0.4 0
-1000 0 1000
0.11 1
NUCKS1
1.6 0.8 0
-1000 0 1000
1 2.2
HIPK2
0.5 0.25 0
-1000 0 1000
0.039 0.81
RPA3
1 0.5 0
-1000 0 1000
0.31 1.3
CSNK1G2
0.5 0.25 0
-1000 0 1000
0.041 0.81
CDV3
0.5 0.25 0
-1000 0 1000
0.072 0.84
FKBP1A
1.2 0.6 0
-1000 0 1000
0.67 1.5
LINC01356
0.6 0.3 0
-1000 0 1000
2.2e-05 0.83
CENPW
0.8 0.4 0
-1000 0 1000
0.21 1.2
CTNNA1
0.8 0.4 0
-1000 0 1000
0.16 1.1
XPO1
1 0.5 0
-1000 0 1000
0.39 1.4
PLAGL2
0.4 0.2 0
-1000 0 1000
0.0014 0.61

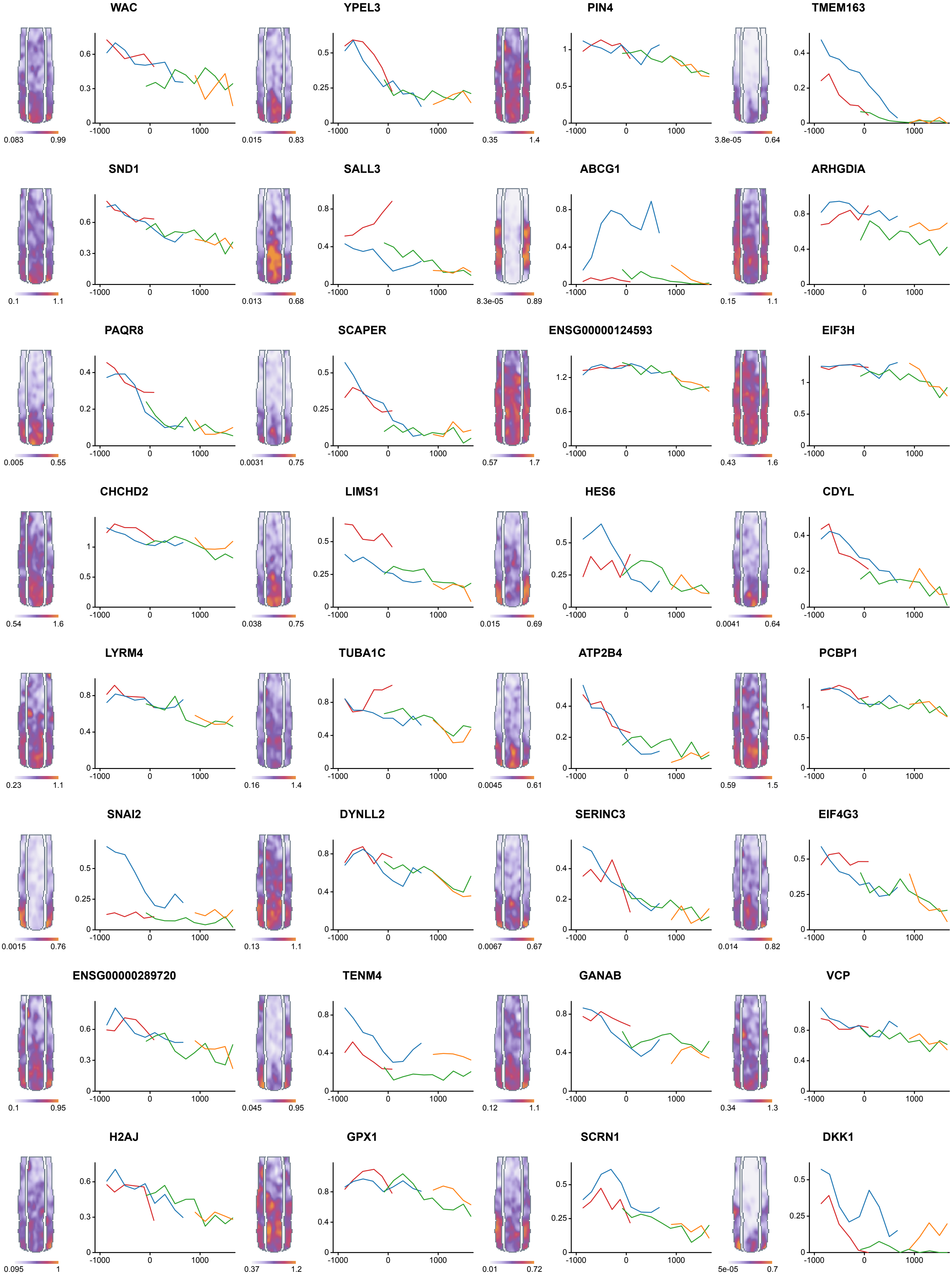

WAC
0.6 0.3 0
-1000 0 1000
0.083 0.99
YPEL3
0.5 0.25 0
-1000 0 1000
0.015 0.83
PIN4
1 0.5 0
-1000 0 1000
0.35 1.4
TMEM163
0.4 0.2 0
-1000 0 1000
3.8e-05 0.64
SND1
0.6 0.3 0
-1000 0 1000
0.1 1.1
SALL3
0.8 0.4 0
-1000 0 1000
0.013 0.68
ABCG1
0.8 0.4 0
-1000 0 1000
8.3e-05 0.89
ARHGDIA
0.8 0.4 0
-1000 0 1000
0.15 1.1
PAQR8
0.4 0.2 0
-1000 0 1000
0.005 0.55
SCAPER
0.5 0.25 0
-1000 0 1000
0.0031 0.75
ENSG00000124593
1.2 0.6 0
-1000 0 1000
0.57 1.7
EIF3H
1 0.5 0
-1000 0 1000
0.43 1.6
CHCHD2
1 0.5 0
-1000 0 1000
0.54 1.6
LIMS1
0.5 0.25 0
-1000 0 1000
0.038 0.75
HES6
0.5 0.25 0
-1000 0 1000
0.015 0.69
CDYL
0.4 0.2 0
-1000 0 1000
0.0041 0.64
LYRM4
0.8 0.4 0
-1000 0 1000
0.23 1.1
TUBA1C
0.8 0.4 0
-1000 0 1000
0.16 1.4
ATP2B4
0.4 0.2 0
-1000 0 1000
0.0045 0.61
PCBP1
1 0.5 0
-1000 0 1000
0.59 1.5
SNAI2
0.5 0.25 0
-1000 0 1000
0.0015 0.76
DYNLL2
0.8 0.4 0
-1000 0 1000
0.13 1.1
SERINC3
0.4 0.2 0
-1000 0 1000
0.0067 0.67
EIF4G3
0.5 0.25 0
-1000 0 1000
0.014 0.82
ENSG00000289720
0.6 0.3 0
-1000 0 1000
0.1 0.95
TENM4
0.8 0.4 0
-1000 0 1000
0.045 0.95
GANAB
0.8 0.4 0
-1000 0 1000
0.12 1.1
VCP
0.8 0.4 0
-1000 0 1000
0.34 1.3
H2AJ
0.6 0.3 0
-1000 0 1000
0.095 1
GPX1
0.8 0.4 0
-1000 0 1000
0.37 1.2
SCRN1
0.5 0.25 0
-1000 0 1000
0.01 0.72
DKK1
0.5 0.25 0
-1000 0 1000
5e-05 0.7

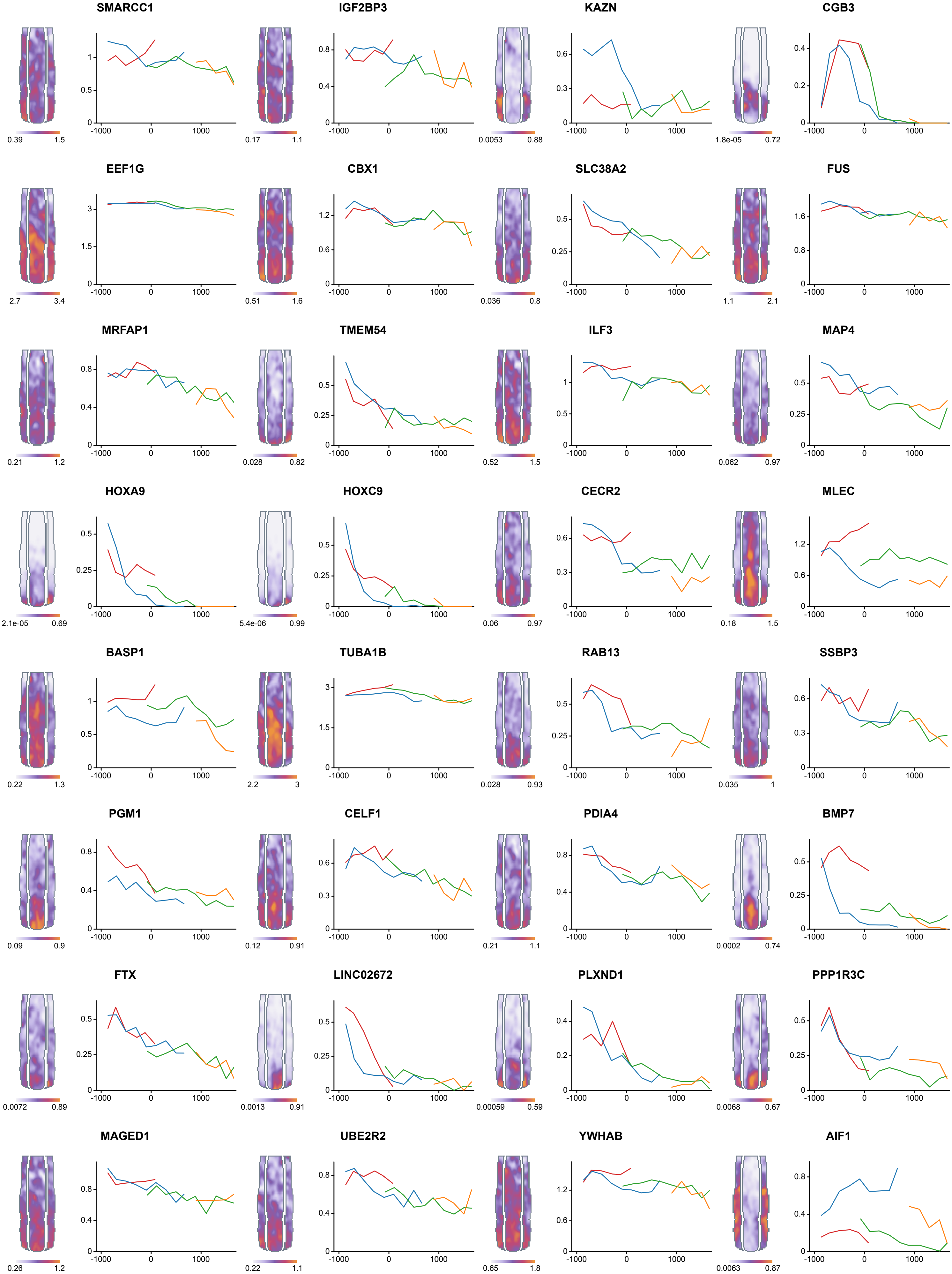

SMARCC1
0, 0.5, 1
-1000, 0, 1000
0.39 1.5
IGF2BP3
0, 0.4, 0.8
-1000, 0, 1000
0.17 1.1
KAZN
0, 0.3, 0.6
-1000, 0, 1000
0.0053 0.88
CGB3
0, 0.2, 0.4
-1000, 0, 1000
1.8e-05 0.72
EEF1G
0, 1.5, 3
-1000, 0, 1000
2.7 3.4
CBX1
0, 0.6, 1.2
-1000, 0, 1000
0.51 1.6
SLC38A2
0, 0.25, 0.5
-1000, 0, 1000
0.036 0.8
FUS
0, 0.8, 1.6
-1000, 0, 1000
1.1 2.1
MRFAP1
0, 0.4, 0.8
-1000, 0, 1000
0.21 1.2
TMEM54
0, 0.25, 0.5
-1000, 0, 1000
0.028 0.82
ILF3
0, 0.5, 1
-1000, 0, 1000
0.52 1.5
MAP4
0, 0.25, 0.5
-1000, 0, 1000
0.062 0.97
HOXA9
0, 0.25, 0.5
-1000, 0, 1000
2.1e-05 0.69
HOXC9
0, 0.25, 0.5
-1000, 0, 1000
5.4e-06 0.99
CECR2
0, 0.3, 0.6
-1000, 0, 1000
0.06 0.97
MLEC
0, 0.6, 1.2
-1000, 0, 1000
0.18 1.5
BASP1
0, 0.5, 1
-1000, 0, 1000
0.22 1.3
TUBA1B
0, 1.5, 3
-1000, 0, 1000
2.2 3
RAB13
0, 0.25, 0.5
-1000, 0, 1000
0.028 0.93
SSBP3
0, 0.3, 0.6
-1000, 0, 1000
0.035 1
PGM1
0, 0.4, 0.8
-1000, 0, 1000
0.09 0.9
CELF1
0, 0.3, 0.6
-1000, 0, 1000
0.12 0.91
PDIA4
0, 0.4, 0.8
-1000, 0, 1000
0.21 1.1
BMP7
0, 0.25, 0.5
-1000, 0, 1000
0.0002 0.74
FTX
0, 0.25, 0.5
-1000, 0, 1000
0.0072 0.89
LINC02672
0, 0.25, 0.5
-1000, 0, 1000
0.0013 0.91
PLXND1
0, 0.2, 0.4
-1000, 0, 1000
0.00059 0.59
PPP1R3C
0, 0.25, 0.5
-1000, 0, 1000
0.0068 0.67
MAGED1
0, 0.4, 0.8
-1000, 0, 1000
0.26 1.2
UBE2R2
0, 0.4, 0.8
-1000, 0, 1000
0.22 1.1
YWHAB
0, 0.6, 1.2
-1000, 0, 1000
0.65 1.8
AIF1
0, 0.4, 0.8
-1000, 0, 1000
0.0063 0.87

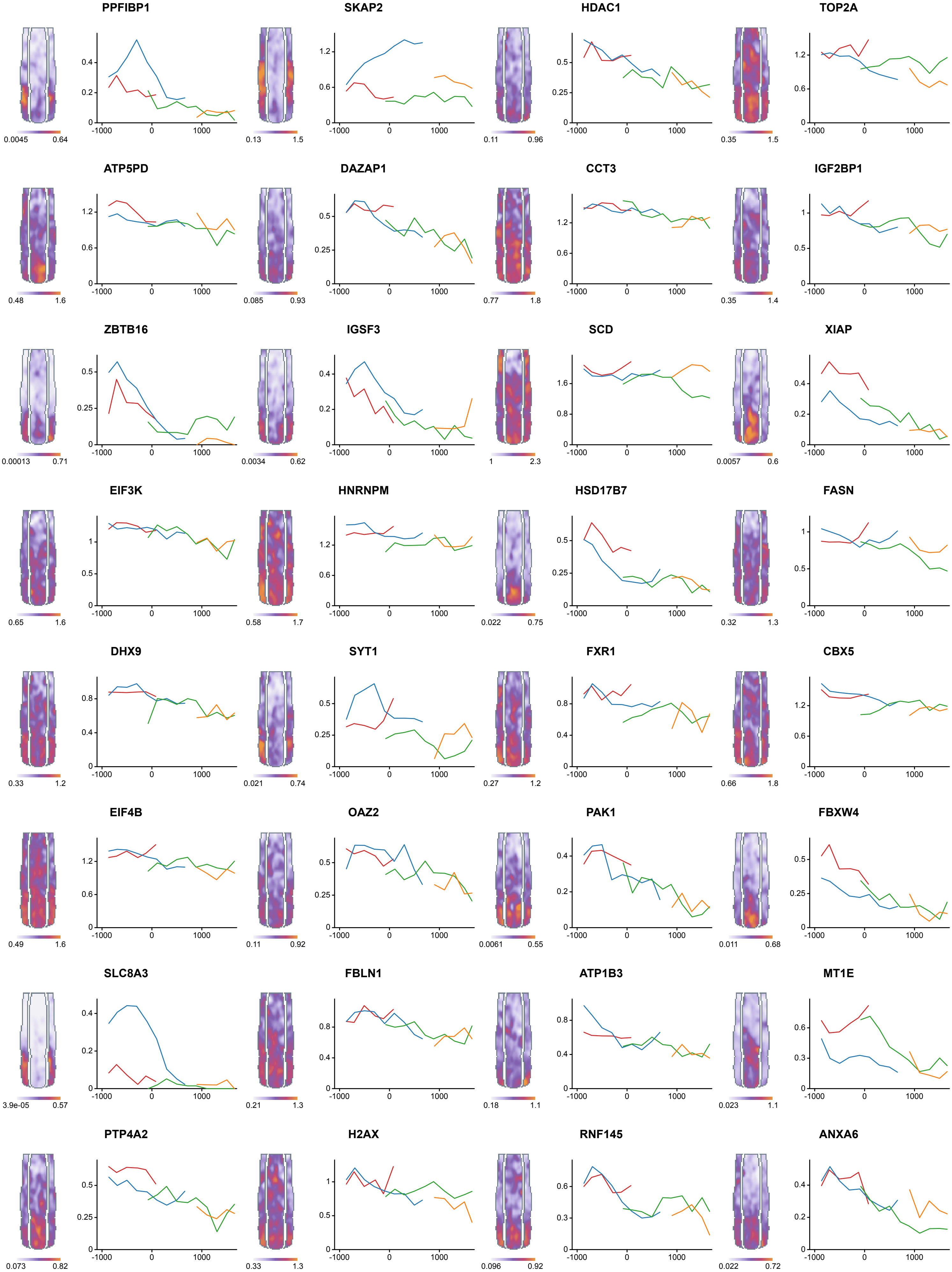

PPFIBP1
0.4
0.2
0
-1000 0 1000
0.0045 0.64
SKAP2
1.2
0.6
0
-1000 0 1000
0.13 1.5
HDAC1
0.5
0.25
0
-1000 0 1000
0.11 0.96
TOP2A
1.2
0.6
0
-1000 0 1000
0.35 1.5
ATP5PD
1.2
0.6
0
-1000 0 1000
0.48 1.6
DAZAP1
0.5
0.25
0
-1000 0 1000
0.085 0.93
CCT3
1.2
0.6
0
-1000 0 1000
0.77 1.8
IGF2BP1
1
0.5
0
-1000 0 1000
0.35 1.4
ZBTB16
0.5
0.25
0
-1000 0 1000
0.00013 0.71
IGSF3
0.4
0.2
0
-1000 0 1000
0.0034 0.62
SCD
1.6
0.8
0
-1000 0 1000
1 2.3
XIAP
0.4
0.2
0
-1000 0 1000
0.0057 0.6
EIF3K
1
0.5
0
-1000 0 1000
0.65 1.6
HNRNPM
1.2
0.6
0
-1000 0 1000
0.58 1.7
HSD17B7
0.5
0.25
0
-1000 0 1000
0.022 0.75
FASN
1
0.5
0
-1000 0 1000
0.32 1.3
DHX9
0.8
0.4
0
-1000 0 1000
0.33 1.2
SYT1
0.5
0.25
0
-1000 0 1000
0.021 0.74
FXR1
0.8
0.4
0
-1000 0 1000
0.27 1.2
CBX5
1.2
0.6
0
-1000 0 1000
0.66 1.8
EIF4B
1.2
0.6
0
-1000 0 1000
0.49 1.6
OAZ2
0.5
0.25
0
-1000 0 1000
0.11 0.92
PAK1
0.4
0.2
0
-1000 0 1000
0.0061 0.55
FBXW4
0.5
0.25
0
-1000 0 1000
0.011 0.68
SLC8A3
0.4
0.2
0
-1000 0 1000
3.9e-05 0.57
FBLN1
0.8
0.4
0
-1000 0 1000
0.21 1.3
ATP1B3
0.8
0.4
0
-1000 0 1000
0.18 1.1
MT1E
0.6
0.3
0
-1000 0 1000
0.023 1.1
PTP4A2
0.5
0.25
0
-1000 0 1000
0.073 0.82
H2AX
1
0.5
0
-1000 0 1000
0.33 1.3
RNF145
0.6
0.3
0
-1000 0 1000
0.096 0.92
ANXA6
0.4
0.2
0
-1000 0 1000
0.022 0.72

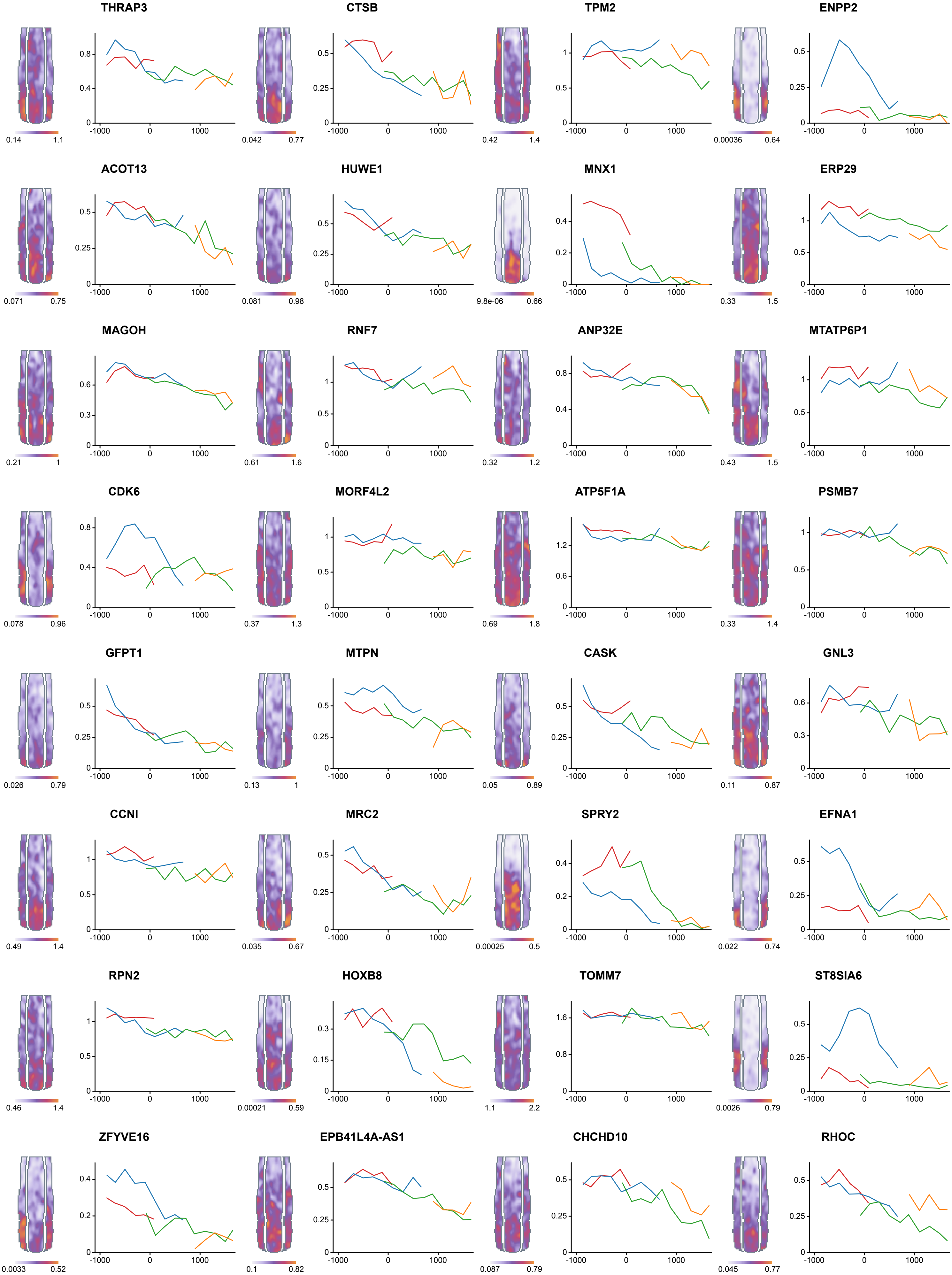

THRAP3
0.8 0.4 0
-1000 0 1000
0.14 1.1
CTSB
0.5 0.25 0
-1000 0 1000
0.042 0.77
TPM2
1 0.5 0
-1000 0 1000
0.42 1.4
ENPP2
0.5 0.25 0
-1000 0 1000
0.00036 0.64
ACOT13
0.5 0.25 0
-1000 0 1000
0.071 0.75
HUWE1
0.5 0.25 0
-1000 0 1000
0.081 0.98
MNX1
0.4 0.2 0
-1000 0 1000
9.8e-06 0.66
ERP29
1 0.5 0
-1000 0 1000
0.33 1.5
MAGOH
0.6 0.3 0
-1000 0 1000
0.21 1
RNF7
1 0.5 0
-1000 0 1000
0.61 1.6
ANP32E
0.8 0.4 0
-1000 0 1000
0.32 1.2
MTATP6P1
1 0.5 0
-1000 0 1000
0.43 1.5
CDK6
0.8 0.4 0
-1000 0 1000
0.078 0.96
MORF4L2
1 0.5 0
-1000 0 1000
0.37 1.3
ATP5F1A
1.2 0.6 0
-1000 0 1000
0.69 1.8
PSMB7
1 0.5 0
-1000 0 1000
0.33 1.4
GFPT1
0.5 0.25 0
-1000 0 1000
0.026 0.79
MTPN
0.5 0.25 0
-1000 0 1000
0.13 1
CASK
0.5 0.25 0
-1000 0 1000
0.05 0.89
GNL3
0.6 0.3 0
-1000 0 1000
0.11 0.87
CCNI
1 0.5 0
-1000 0 1000
0.49 1.4
MRC2
0.5 0.25 0
-1000 0 1000
0.035 0.67
SPRY2
0.4 0.2 0
-1000 0 1000
0.00025 0.5
EFNA1
0.5 0.25 0
-1000 0 1000
0.022 0.74
RPN2
1 0.5 0
-1000 0 1000
0.46 1.4
HOXB8
0.3 0.15 0
-1000 0 1000
0.00021 0.59
TOMM7
1.6 0.8 0
-1000 0 1000
1.1 2.2
ST8SIA6
0.5 0.25 0
-1000 0 1000
0.0026 0.79
ZFYVE16
0.4 0.2 0
-1000 0 1000
0.0033 0.52
EPB41L4A-AS1
0.5 0.25 0
-1000 0 1000
0.1 0.82
CHCHD10
0.5 0.25 0
-1000 0 1000
0.087 0.79
RHOC
0.5 0.25 0
-1000 0 1000
0.045 0.77

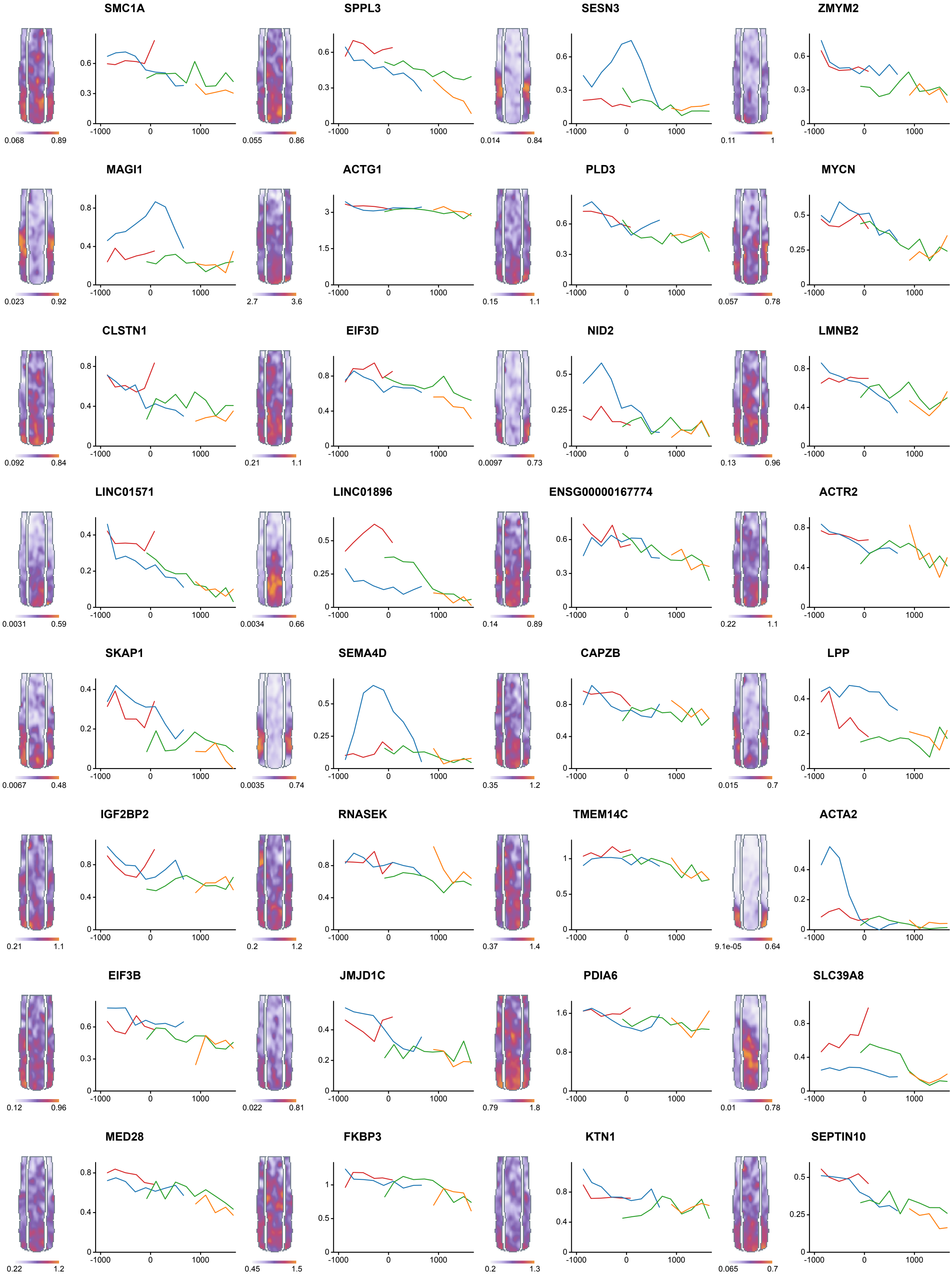

SMC1A
0.6
0.3
0
-1000 0 1000
0.068 0.89
SPPL3
0.6
0.3
0
-1000 0 1000
0.055 0.86
SESN3
0.6
0.3
0
-1000 0 1000
0.014 0.84
ZMYM2
0.6
0.3
0
-1000 0 1000
0.11 1
MAGI1
0.8
0.4
0
-1000 0 1000
0.023 0.92
ACTG1
3
1.5
0
-1000 0 1000
2.7 3.6
PLD3
0.6
0.3
0
-1000 0 1000
0.15 1.1
MYCN
0.5
0.25
0
-1000 0 1000
0.057 0.78
CLSTN1
0.8
0.4
0
-1000 0 1000
0.092 0.84
EIF3D
0.8
0.4
0
-1000 0 1000
0.21 1.1
NID2
0.5
0.25
0
-1000 0 1000
0.0097 0.73
LMNB2
0.8
0.4
0
-1000 0 1000
0.13 0.96
LINC01571
0.4
0.2
0
-1000 0 1000
0.0031 0.59
LINC01896
0.5
0.25
0
-1000 0 1000
0.0034 0.66
ENSG00000167774
0.6
0.3
0
-1000 0 1000
0.14 0.89
ACTR2
0.8
0.4
0
-1000 0 1000
0.22 1.1
SKAP1
0.4
0.2
0
-1000 0 1000
0.0067 0.48
SEMA4D
0.5
0.25
0
-1000 0 1000
0.0035 0.74
CAPZB
0.8
0.4
0
-1000 0 1000
0.35 1.2
LPP
0.4
0.2
0
-1000 0 1000
0.015 0.7
IGF2BP2
0.8
0.4
0
-1000 0 1000
0.21 1.1
RNASEK
0.8
0.4
0
-1000 0 1000
0.2 1.2
TMEM14C
1
0.5
0
-1000 0 1000
0.37 1.4
ACTA2
0.4
0.2
0
-1000 0 1000
9.1e-05 0.64
EIF3B
0.6
0.3
0
-1000 0 1000
0.12 0.96
JMJD1C
0.4
0.2
0
-1000 0 1000
0.022 0.81
PDIA6
1.6
0.8
0
-1000 0 1000
0.79 1.8
SLC39A8
0.8
0.4
0
-1000 0 1000
0.01 0.78
MED28
0.8
0.4
0
-1000 0 1000
0.22 1.2
FKBP3
1
0.5
0
-1000 0 1000
0.45 1.5
KTN1
0.8
0.4
0
-1000 0 1000
0.2 1.3
SEPTIN10
0.5
0.25
0
-1000 0 1000
0.065 0.7

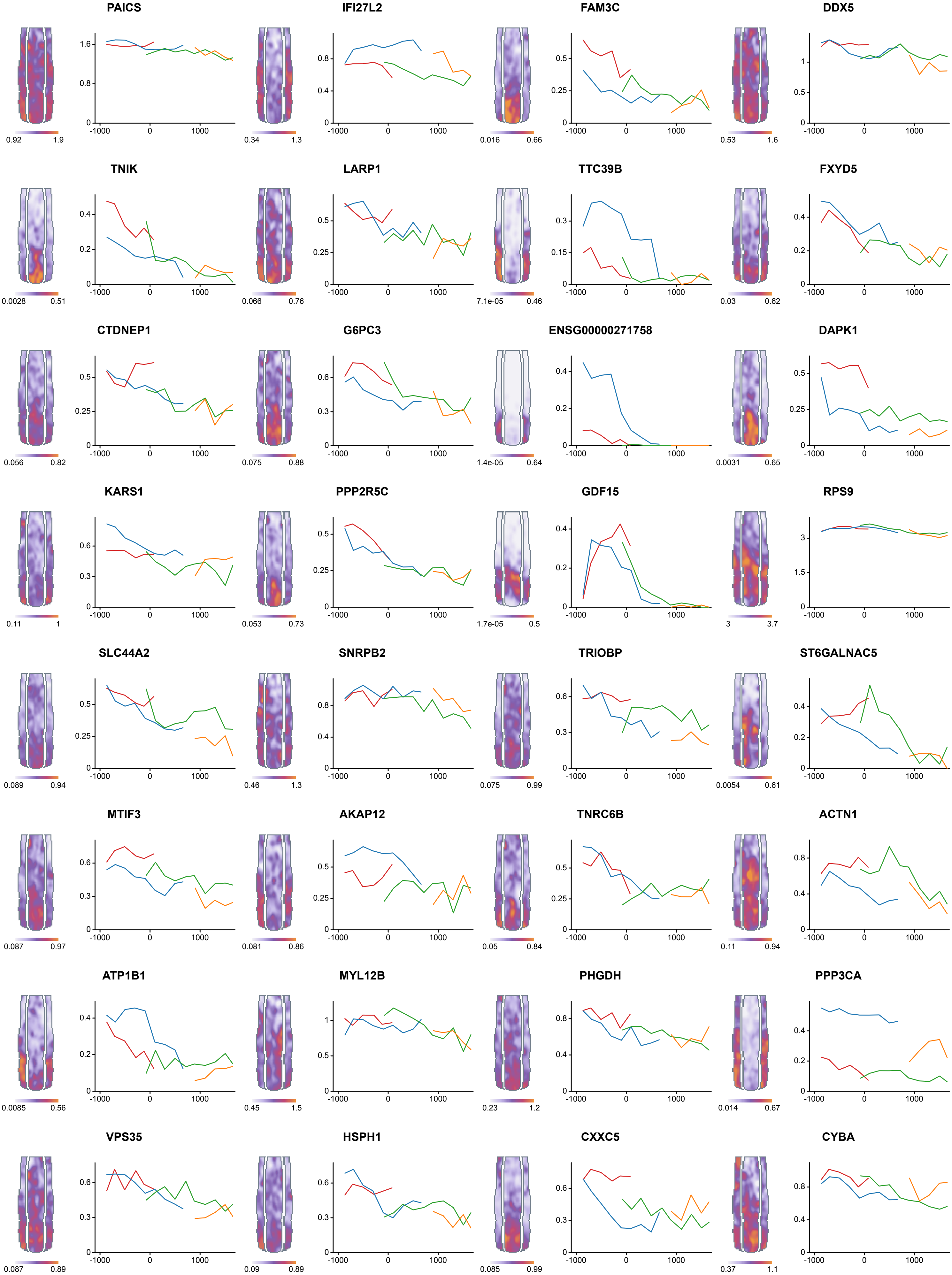

PAICS
0.92 1.9
0 0.8 1.6
-1000 0 1000
IFI27L2
0.34 1.3
0 0.4 0.8
-1000 0 1000
FAM3C
0.016 0.66
0 0.25 0.5
-1000 0 1000
DDX5
0.53 1.6
0 0.5 1
-1000 0 1000
TNIK
0.0028 0.51
0 0.2 0.4
-1000 0 1000
LARP1
0.066 0.76
0 0.25 0.5
-1000 0 1000
TTC39B
7.1e-05 0.46
0 0.15 0.3
-1000 0 1000
FXYD5
0.03 0.62
0 0.2 0.4
-1000 0 1000
CTDNEP1
0.056 0.82
0 0.25 0.5
-1000 0 1000
G6PC3
0.075 0.88
0 0.3 0.6
-1000 0 1000
ENSG00000271758
1.4e-05 0.64
0 0.2 0.4
-1000 0 1000
DAPK1
0.0031 0.65
0 0.25 0.5
-1000 0 1000
KARS1
0.11 1
0 0.3 0.6
-1000 0 1000
PPP2R5C
0.053 0.73
0 0.25 0.5
-1000 0 1000
GDF15
1.7e-05 0.5
0 0.2 0.4
-1000 0 1000
RPS9
3 3.7
0 1.5 3
-1000 0 1000
SLC44A2
0.089 0.94
0 0.25 0.5
-1000 0 1000
SNRPB2
0.46 1.3
0 0.4 0.8
-1000 0 1000
TRIOBP
0.075 0.99
0 0.3 0.6
-1000 0 1000
ST6GALNAC5
0.0054 0.61
0 0.2 0.4
-1000 0 1000
MTIF3
0.087 0.97
0 0.3 0.6
-1000 0 1000
AKAP12
0.081 0.86
0 0.25 0.5
-1000 0 1000
TNRC6B
0.05 0.84
0 0.25 0.5
-1000 0 1000
ACTN1
0.11 0.94
0 0.4 0.8
-1000 0 1000
ATP1B1
0.0085 0.56
0 0.2 0.4
-1000 0 1000
MYL12B
0.45 1.5
0 0.5 1
-1000 0 1000
PHGDH
0.23 1.2
0 0.4 0.8
-1000 0 1000
PPP3CA
0.014 0.67
0 0.2 0.4
-1000 0 1000
VPS35
0.087 0.89
0 0.3 0.6
-1000 0 1000
HSPH1
0.09 0.89
0 0.3 0.6
-1000 0 1000
CXXC5
0.085 0.99
0 0.3 0.6
-1000 0 1000
CYBA
0.37 1.1
0 0.4 0.8
-1000 0 1000

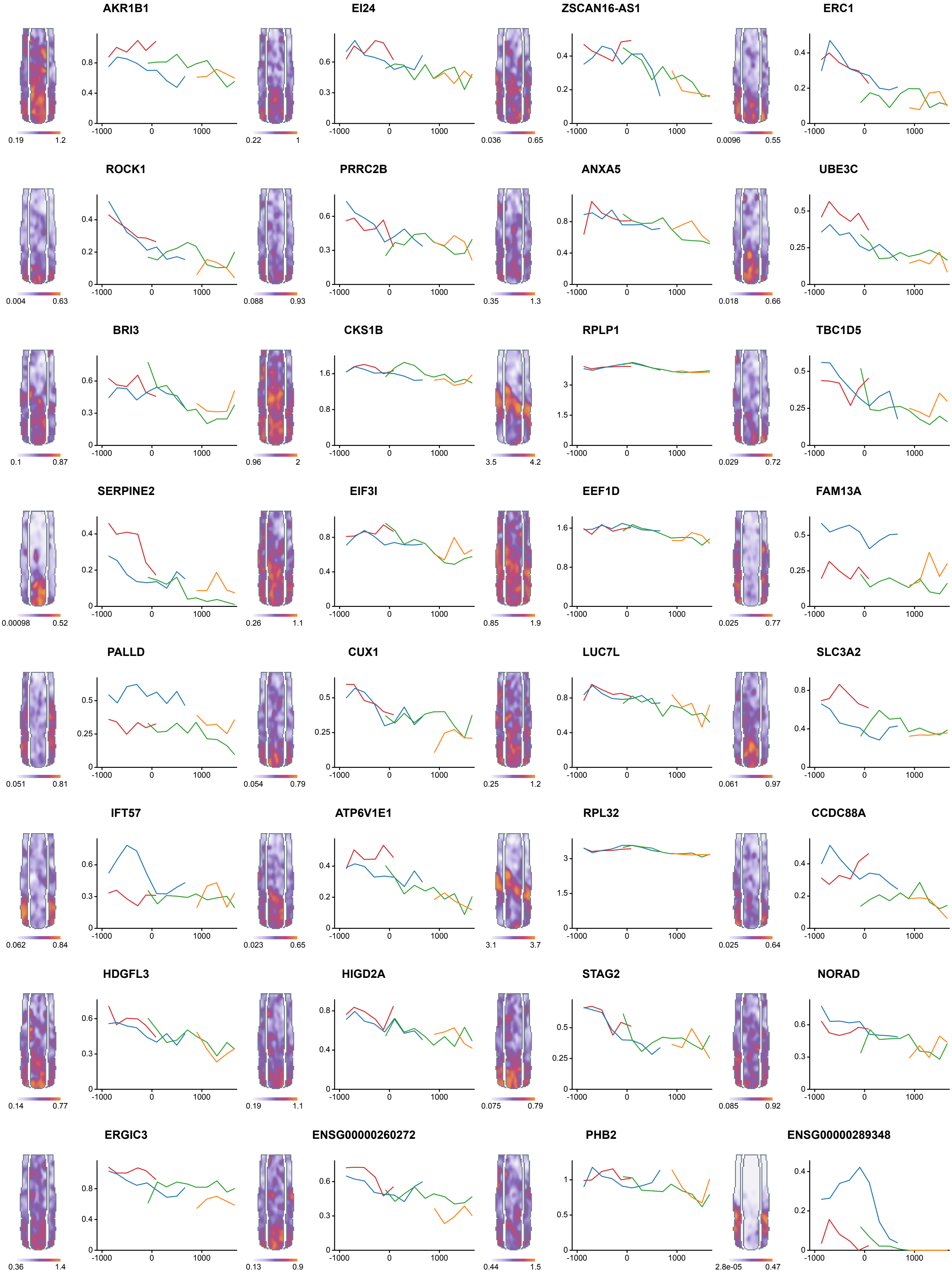

AKR1B1
0.8 0.4 0
-1000 0 1000
0.19 1.2

EI24
0.6 0.3 0
-1000 0 1000
0.22 1

ZSCAN16-AS1
0.4 0.2 0
-1000 0 1000
0.036 0.65

ERC1
0.4 0.2 0
-1000 0 1000
0.0096 0.55

ROCK1
0.4 0.2 0
-1000 0 1000
0.004 0.63

PRRC2B
0.6 0.3 0
-1000 0 1000
0.088 0.93

ANXA5
0.8 0.4 0
-1000 0 1000
0.35 1.3

UBE3C
0.5 0.25 0
-1000 0 1000
0.018 0.66

BRI3
0.6 0.3 0
-1000 0 1000
0.1 0.87

CKS1B
1.6 0.8 0
-1000 0 1000
0.96 2

RPLP1
3 1.5 0
-1000 0 1000
3.5 4.2

TBC1D5
0.5 0.25 0
-1000 0 1000
0.029 0.72

SERPINE2
0.4 0.2 0
-1000 0 1000
0.00098 0.52

EIF3I
0.8 0.4 0
-1000 0 1000
0.26 1.1

EEF1D
1.6 0.8 0
-1000 0 1000
0.85 1.9

FAM13A
0.5 0.25 0
-1000 0 1000
0.025 0.77

PALLD
0.5 0.25 0
-1000 0 1000
0.051 0.81

CUX1
0.5 0.25 0
-1000 0 1000
0.054 0.79

LUC7L
0.8 0.4 0
-1000 0 1000
0.25 1.2

SLC3A2
0.8 0.4 0
-1000 0 1000
0.061 0.97

IFT57
0.6 0.3 0
-1000 0 1000
0.062 0.84

ATP6V1E1
0.4 0.2 0
-1000 0 1000
0.023 0.65

RPL32
3 1.5 0
-1000 0 1000
3.1 3.7

CCDC88A
0.4 0.2 0
-1000 0 1000
0.025 0.64

HDGFL3
0.6 0.3 0
-1000 0 1000
0.14 0.77

HIGD2A
0.8 0.4 0
-1000 0 1000
0.19 1.1

STAG2
0.5 0.25 0
-1000 0 1000
0.075 0.79

NORAD
0.6 0.3 0
-1000 0 1000
0.085 0.92

ERGIC3
0.8 0.4 0
-1000 0 1000
0.36 1.4

ENSG00000260272
0.6 0.3 0
-1000 0 1000
0.13 0.9

PHB2
1 0.5 0
-1000 0 1000
0.44 1.5

ENSG00000289348
0.4 0.2 0
-1000 0 1000
2.8e-05 0.47

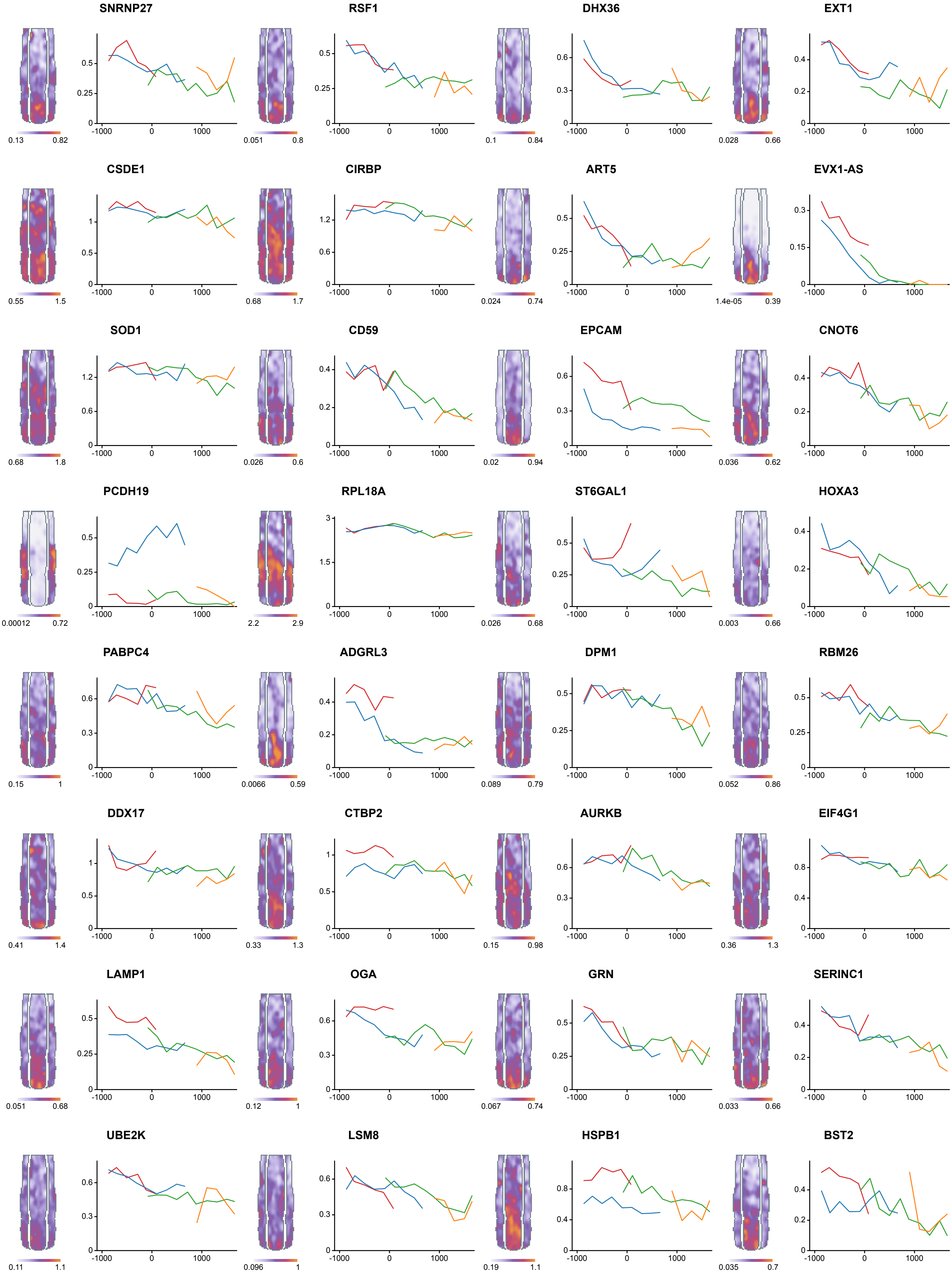

SNRNP27
0.5
0.25
0
-1000 0 1000
0.13 0.82
RSF1
0.5
0.25
0
-1000 0 1000
0.051 0.8
DHX36
0.6
0.3
0
-1000 0 1000
0.1 0.84
EXT1
0.4
0.2
0
-1000 0 1000
0.028 0.66
CSDE1
1
0.5
0
-1000 0 1000
0.55 1.5
CIRBP
1.2
0.6
0
-1000 0 1000
0.68 1.7
ART5
0.5
0.25
0
-1000 0 1000
0.024 0.74
EVX1-AS
0.3
0.15
0
-1000 0 1000
1.4e-05 0.39
SOD1
1.2
0.6
0
-1000 0 1000
0.68 1.8
CD59
0.4
0.2
0
-1000 0 1000
0.026 0.6
EPCAM
0.6
0.3
0
-1000 0 1000
0.02 0.94
CNOT6
0.4
0.2
0
-1000 0 1000
0.036 0.62
PCDH19
0.5
0.25
0
-1000 0 1000
0.00012 0.72
RPL18A
3
1.5
0
-1000 0 1000
2.2 2.9
ST6GAL1
0.5
0.25
0
-1000 0 1000
0.026 0.68
HOXA3
0.4
0.2
0
-1000 0 1000
0.003 0.66
PABPC4
0.6
0.3
0
-1000 0 1000
0.15 1
ADGRL3
0.4
0.2
0
-1000 0 1000
0.0066 0.59
DPM1
0.5
0.25
0
-1000 0 1000
0.089 0.79
RBM26
0.5
0.25
0
-1000 0 1000
0.052 0.86
DDX17
1
0.5
0
-1000 0 1000
0.41 1.4
CTBP2
1
0.5
0
-1000 0 1000
0.33 1.3
AURKB
0.6
0.3
0
-1000 0 1000
0.15 0.98
EIF4G1
0.8
0.4
0
-1000 0 1000
0.36 1.3
LAMP1
0.5
0.25
0
-1000 0 1000
0.051 0.68
OGA
0.6
0.3
0
-1000 0 1000
0.12 1
GRN
0.5
0.25
0
-1000 0 1000
0.067 0.74
SERINC1
0.4
0.2
0
-1000 0 1000
0.033 0.66
UBE2K
0.6
0.3
0
-1000 0 1000
0.11 1.1
LSM8
0.6
0.3
0
-1000 0 1000
0.096 1
HSPB1
0.8
0.4
0
-1000 0 1000
0.19 1.1
BST2
0.4
0.2
0
-1000 0 1000
0.035 0.7

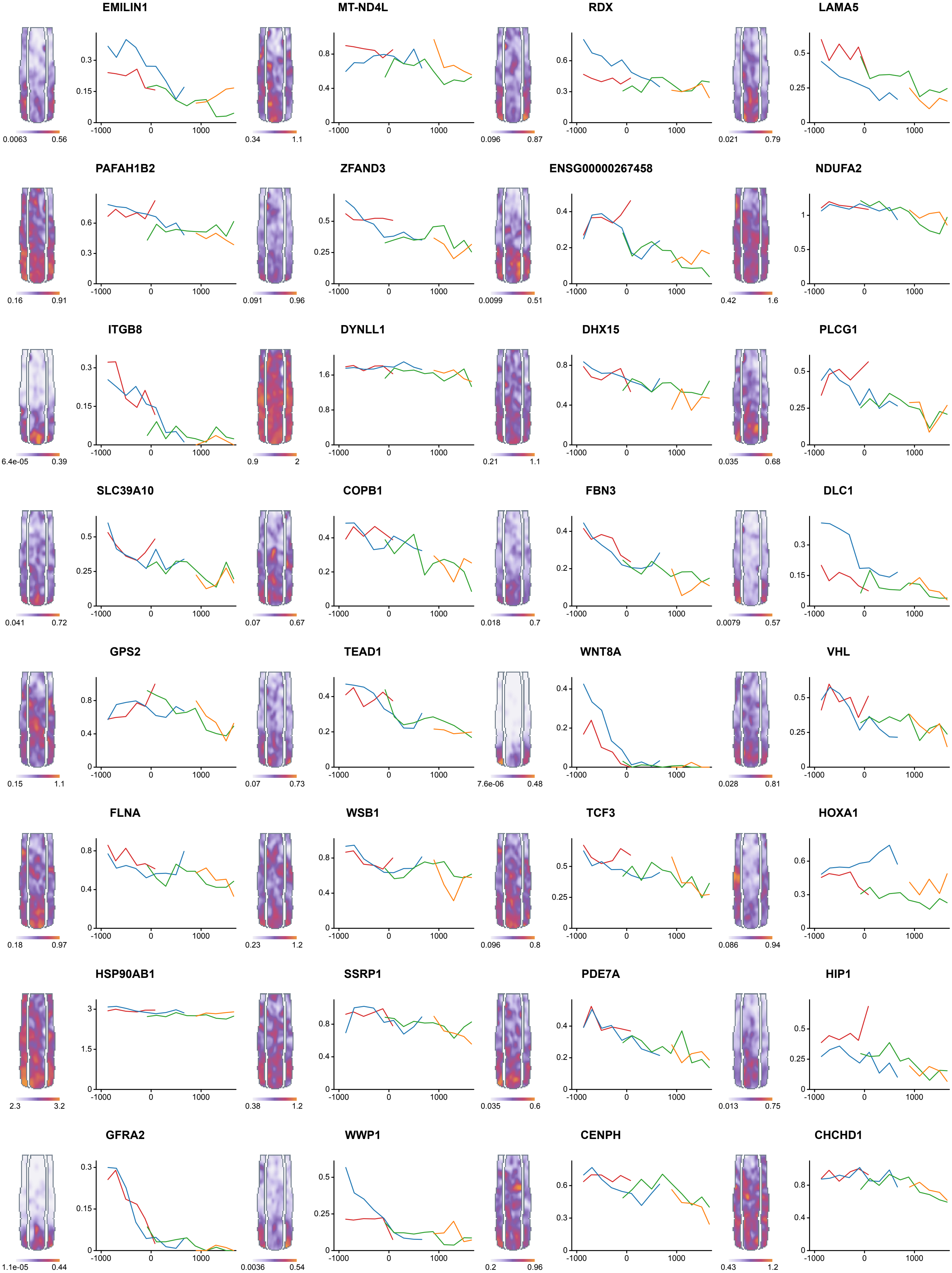

EMILIN1
0.3
0.15
0
-1000 0 1000
0.0063 0.56
MT-ND4L
0.8
0.4
0
-1000 0 1000
0.34 1.1
RDX
0.6
0.3
0
-1000 0 1000
0.096 0.87
LAMA5
0.5
0.25
0
-1000 0 1000
0.021 0.79
PAFAH1B2
0.6
0.3
0
-1000 0 1000
0.16 0.91
ZFAND3
0.5
0.25
0
-1000 0 1000
0.091 0.96
ENSG00000267458
0.4
0.2
0
-1000 0 1000
0.0099 0.51
NDUFA2
1
0.5
0
-1000 0 1000
0.42 1.6
ITGB8
0.3
0.15
0
-1000 0 1000
6.4e-05 0.39
DYNLL1
1.6
0.8
0
-1000 0 1000
0.9 2
DHX15
0.8
0.4
0
-1000 0 1000
0.21 1.1
PLCG1
0.5
0.25
0
-1000 0 1000
0.035 0.68
SLC39A10
0.5
0.25
0
-1000 0 1000
0.041 0.72
COPB1
0.4
0.2
0
-1000 0 1000
0.07 0.67
FBN3
0.4
0.2
0
-1000 0 1000
0.018 0.7
DLC1
0.3
0.15
0
-1000 0 1000
0.0079 0.57
GPS2
0.8
0.4
0
-1000 0 1000
0.15 1.1
TEAD1
0.4
0.2
0
-1000 0 1000
0.07 0.73
WNT8A
0.4
0.2
0
-1000 0 1000
7.6e-06 0.48
VHL
0.5
0.25
0
-1000 0 1000
0.028 0.81
FLNA
0.8
0.4
0
-1000 0 1000
0.18 0.97
WSB1
0.8
0.4
0
-1000 0 1000
0.23 1.2
TCF3
0.5
0.25
0
-1000 0 1000
0.096 0.8
HOXA1
0.6
0.3
0
-1000 0 1000
0.086 0.94
HSP90AB1
3
1.5
0
-1000 0 1000
2.3 3.2
SSRP1
0.8
0.4
0
-1000 0 1000
0.38 1.2
PDE7A
0.4
0.2
0
-1000 0 1000
0.035 0.6
HIP1
0.5
0.25
0
-1000 0 1000
0.013 0.75
GFRA2
0.3
0.15
0
-1000 0 1000
1.1e-05 0.44
WWP1
0.5
0.25
0
-1000 0 1000
0.0036 0.54
CENPH
0.6
0.3
0
-1000 0 1000
0.2 0.96
CHCHD1
0.8
0.4
0
-1000 0 1000
0.43 1.2

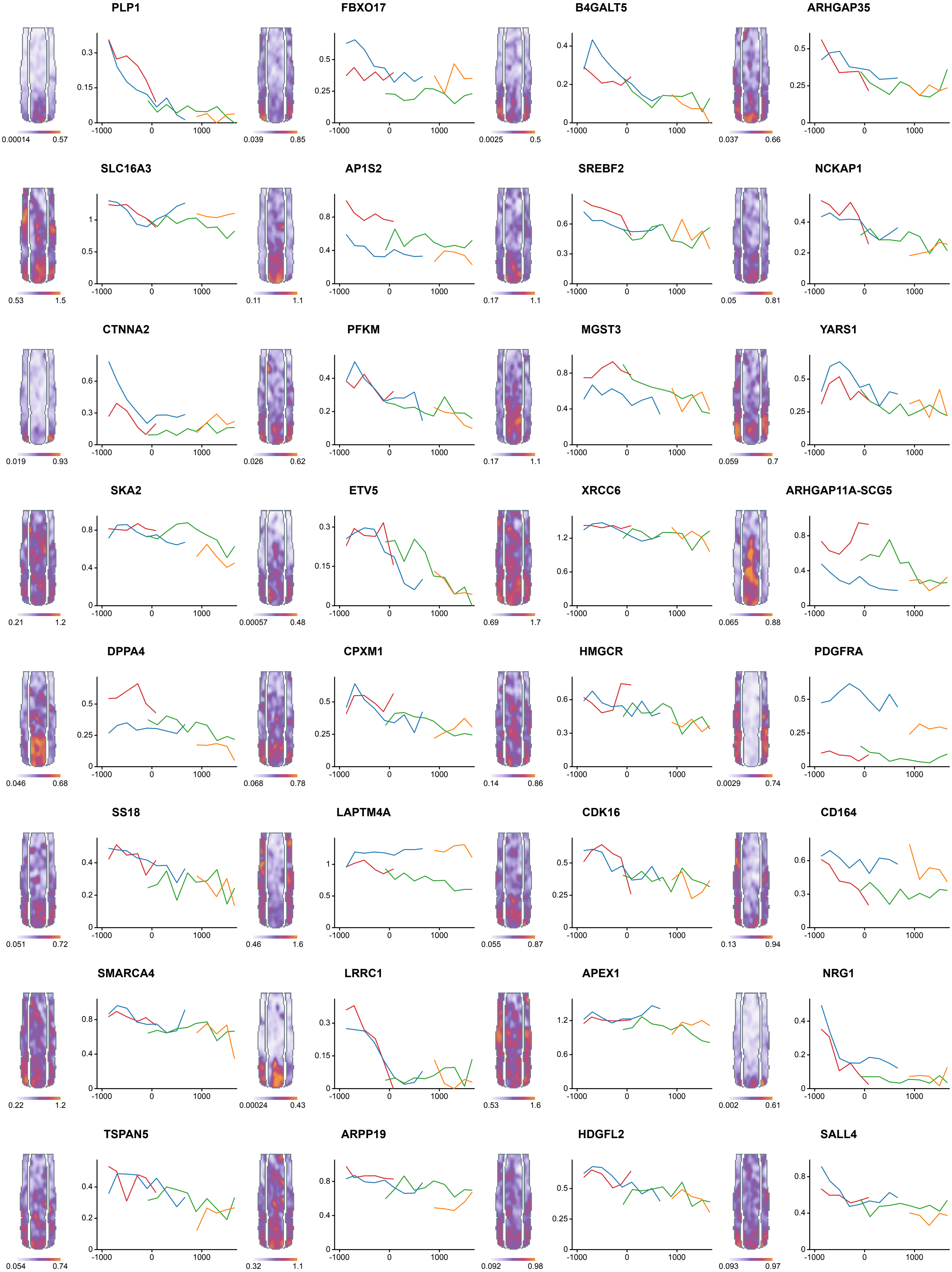

PLP1
0.3 0.15 0
-1000 0 1000
0.00014 0.57
FBXO17
0.5 0.25 0
-1000 0 1000
0.039 0.85
B4GALT5
0.4 0.2 0
-1000 0 1000
0.0025 0.5
ARHGAP35
0.5 0.25 0
-1000 0 1000
0.037 0.66
SLC16A3
1 0.5 0
-1000 0 1000
0.53 1.5
AP1S2
0.8 0.4 0
-1000 0 1000
0.11 1.1
SREBF2
0.6 0.3 0
-1000 0 1000
0.17 1.1
NCKAP1
0.4 0.2 0
-1000 0 1000
0.05 0.81
CTNNA2
0.6 0.3 0
-1000 0 1000
0.019 0.93
PFKM
0.4 0.2 0
-1000 0 1000
0.026 0.62
MGST3
0.8 0.4 0
-1000 0 1000
0.17 1.1
YARS1
0.5 0.25 0
-1000 0 1000
0.059 0.7
SKA2
0.8 0.4 0
-1000 0 1000
0.21 1.2
ETV5
0.3 0.15 0
-1000 0 1000
0.00057 0.48
XRCC6
1.2 0.6 0
-1000 0 1000
0.69 1.7
ARHGAP11A-SCG5
0.8 0.4 0
-1000 0 1000
0.065 0.88
DPPA4
0.5 0.25 0
-1000 0 1000
0.046 0.68
CPXM1
0.5 0.25 0
-1000 0 1000
0.068 0.78
HMGCR
0.6 0.3 0
-1000 0 1000
0.14 0.86
PDGFRA
0.5 0.25 0
-1000 0 1000
0.0029 0.74
SS18
0.4 0.2 0
-1000 0 1000
0.051 0.72
LAPTM4A
1 0.5 0
-1000 0 1000
0.46 1.6
CDK16
0.5 0.25 0
-1000 0 1000
0.055 0.87
CD164
0.6 0.3 0
-1000 0 1000
0.13 0.94
SMARCA4
0.8 0.4 0
-1000 0 1000
0.22 1.2
LRRC1
0.3 0.15 0
-1000 0 1000
0.00024 0.43
APEX1
1.2 0.6 0
-1000 0 1000
0.53 1.6
NRG1
0.4 0.2 0
-1000 0 1000
0.002 0.61
TSPAN5
0.4 0.2 0
-1000 0 1000
0.054 0.74
ARPP19
0.8 0.4 0
-1000 0 1000
0.32 1.1
HDGFL2
0.5 0.25 0
-1000 0 1000
0.092 0.98
SALL4
0.8 0.4 0
-1000 0 1000
0.093 0.97

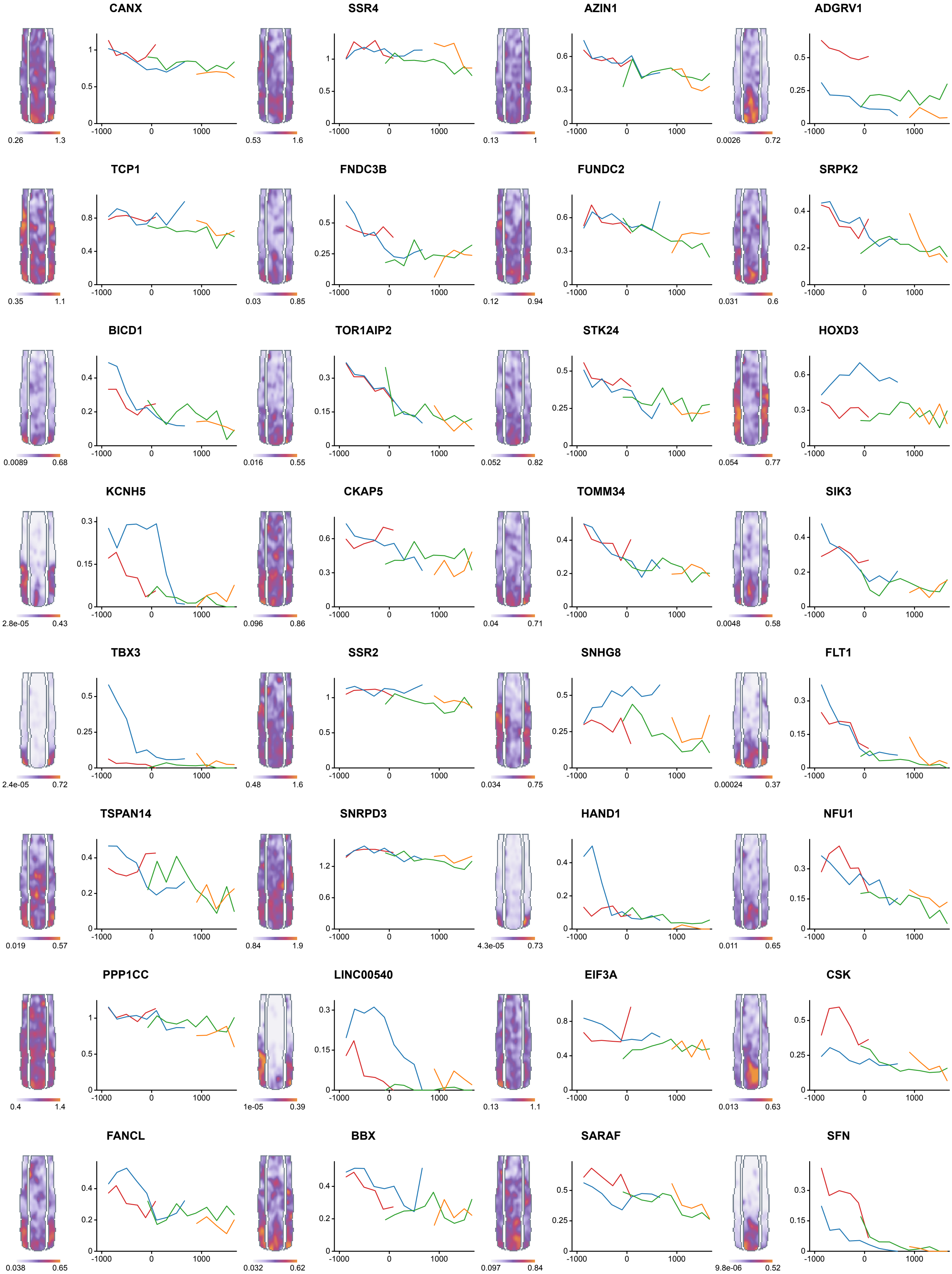

CANX
1
0.5
0
-1000 0 1000
0.26 1.3
SSR4
1
0.5
0
-1000 0 1000
0.53 1.6
AZIN1
0.6
0.3
0
-1000 0 1000
0.13 1
ADGRV1
0.5
0.25
0
-1000 0 1000
0.0026 0.72
TCP1
0.8
0.4
0
-1000 0 1000
0.35 1.1
FNDC3B
0.5
0.25
0
-1000 0 1000
0.03 0.85
FUNDC2
0.6
0.3
0
-1000 0 1000
0.12 0.94
SRPK2
0.4
0.2
0
-1000 0 1000
0.031 0.6
BICD1
0.4
0.2
0
-1000 0 1000
0.0089 0.68
TOR1AIP2
0.3
0.15
0
-1000 0 1000
0.016 0.55
STK24
0.5
0.25
0
-1000 0 1000
0.052 0.82
HOXD3
0.6
0.3
0
-1000 0 1000
0.054 0.77
KCNH5
0.3
0.15
0
-1000 0 1000
2.8e-05 0.43
CKAP5
0.6
0.3
0
-1000 0 1000
0.096 0.86
TOMM34
0.4
0.2
0
-1000 0 1000
0.04 0.71
SIK3
0.4
0.2
0
-1000 0 1000
0.0048 0.58
TBX3
0.5
0.25
0
-1000 0 1000
2.4e-05 0.72
SSR2
1
0.5
0
-1000 0 1000
0.48 1.6
SNHG8
0.5
0.25
0
-1000 0 1000
0.034 0.75
FLT1
0.3
0.15
0
-1000 0 1000
0.00024 0.37
TSPAN14
0.4
0.2
0
-1000 0 1000
0.019 0.57
SNRPD3
1.2
0.6
0
-1000 0 1000
0.84 1.9
HAND1
0.4
0.2
0
-1000 0 1000
4.3e-05 0.73
NFU1
0.3
0.15
0
-1000 0 1000
0.011 0.65
PPP1CC
1
0.5
0
-1000 0 1000
0.4 1.4
LINC00540
0.3
0.15
0
-1000 0 1000
1e-05 0.39
EIF3A
0.8
0.4
0
-1000 0 1000
0.13 1.1
CSK
0.5
0.25
0
-1000 0 1000
0.013 0.63
FANCL
0.4
0.2
0
-1000 0 1000
0.038 0.65
BBX
0.4
0.2
0
-1000 0 1000
0.032 0.62
SARAF
0.5
0.25
0
-1000 0 1000
0.097 0.84
SFN
0.3
0.15
0
-1000 0 1000
9.8e-06 0.52

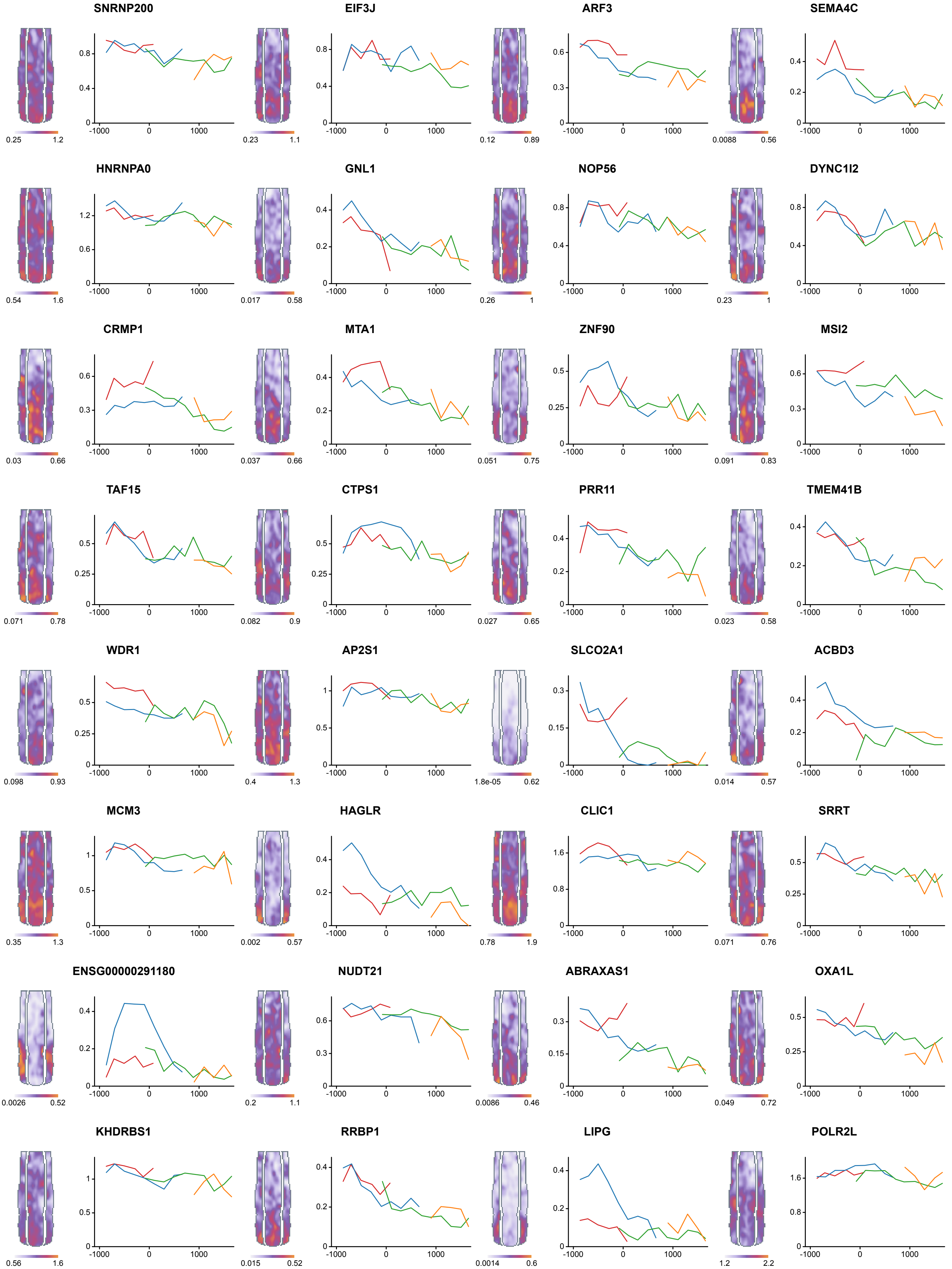

SNRNP200
0.8
0.4
0
-1000 0 1000
0.25 1.2

EIF3J
0.8
0.4
0
-1000 0 1000
0.23 1.1

ARF3
0.6
0.3
0
-1000 0 1000
0.12 0.89

SEMA4C
0.4
0.2
0
-1000 0 1000
0.0088 0.56

HNRNPA0
1.2
0.6
0
-1000 0 1000
0.54 1.6

GNL1
0.4
0.2
0
-1000 0 1000
0.017 0.58

NOP56
0.8
0.4
0
-1000 0 1000
0.26 1

DYNC1I2
0.8
0.4
0
-1000 0 1000
0.23 1

CRMP1
0.6
0.3
0
-1000 0 1000
0.03 0.66

MTA1
0.4
0.2
0
-1000 0 1000
0.037 0.66

ZNF90
0.5
0.25
0
-1000 0 1000
0.051 0.75

MSI2
0.6
0.3
0
-1000 0 1000
0.091 0.83

TAF15
0.5
0.25
0
-1000 0 1000
0.071 0.78

CTPS1
0.5
0.25
0
-1000 0 1000
0.082 0.9

PRR11
0.4
0.2
0
-1000 0 1000
0.027 0.65

TMEM41B
0.4
0.2
0
-1000 0 1000
0.023 0.58

WDR1
0.5
0.25
0
-1000 0 1000
0.098 0.93

AP2S1
1
0.5
0
-1000 0 1000
0.4 1.3

SLCO2A1
0.3
0.15
0
-1000 0 1000
1.8e-05 0.62

ACBD3
0.4
0.2
0
-1000 0 1000
0.014 0.57

MCM3
1
0.5
0
-1000 0 1000
0.35 1.3

HAGLR
0.4
0.2
0
-1000 0 1000
0.002 0.57

CLIC1
1.6
0.8
0
-1000 0 1000
0.78 1.9

SRRT
0.5
0.25
0
-1000 0 1000
0.071 0.76

ENSG00000291180
0.4
0.2
0
-1000 0 1000
0.0026 0.52

NUDT21
0.6
0.3
0
-1000 0 1000
0.2 1.1

ABRAXAS1
0.3
0.15
0
-1000 0 1000
0.0086 0.46

OXA1L
0.5
0.25
0
-1000 0 1000
0.049 0.72

KHDRBS1
1
0.5
0
-1000 0 1000
0.56 1.6

RRBP1
0.4
0.2
0
-1000 0 1000
0.015 0.52

LIPG
0.4
0.2
0
-1000 0 1000
0.0014 0.6

POLR2L
1.6
0.8
0
-1000 0 1000
1.2 2.2

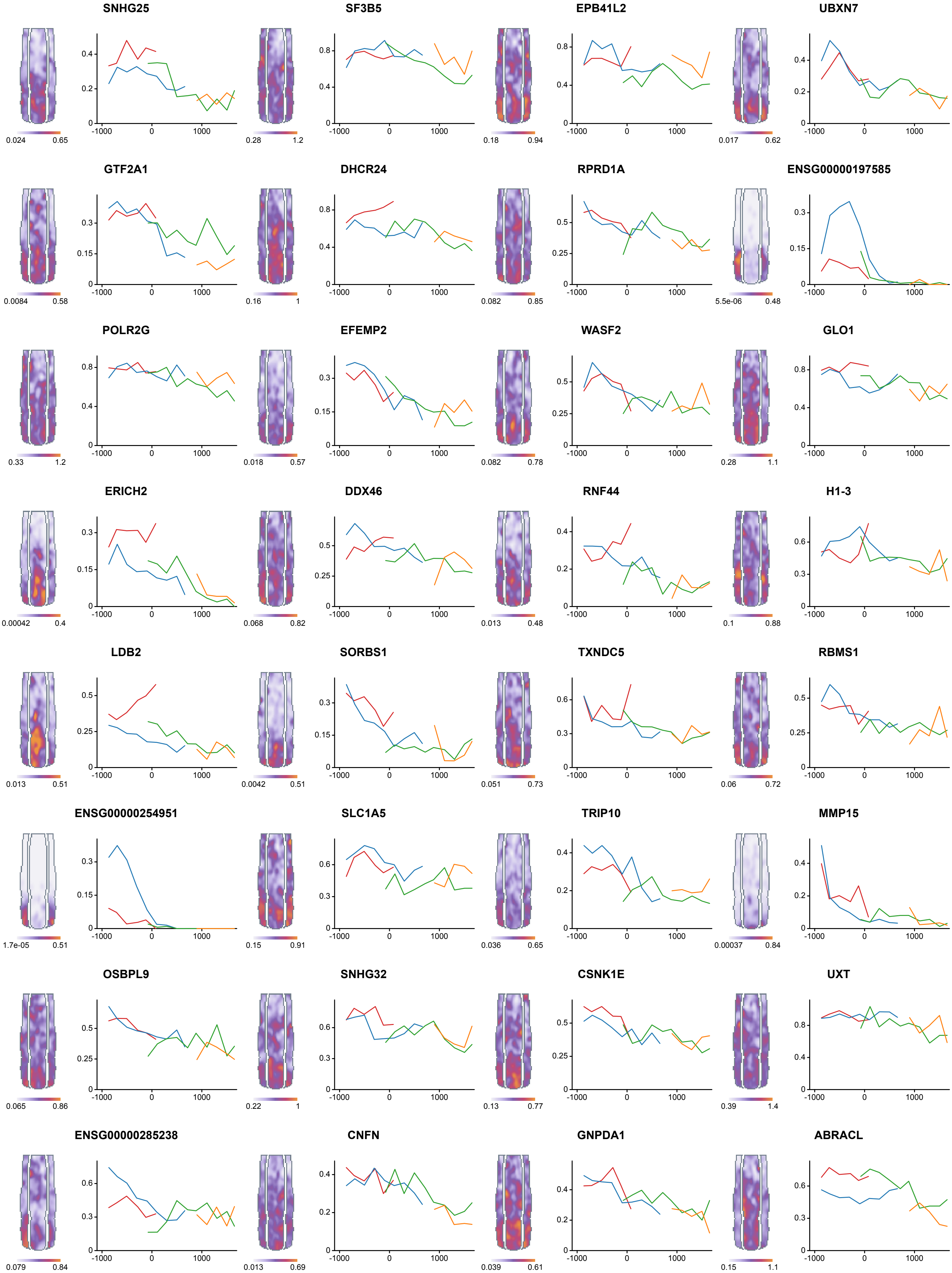

SNHG25
0.4 0.2 0
-1000 0 1000
0.024 0.65
SF3B5
0.8 0.4 0
-1000 0 1000
0.28 1.2
EPB41L2
0.8 0.4 0
-1000 0 1000
0.18 0.94
UBXN7
0.4 0.2 0
-1000 0 1000
0.017 0.62
GTF2A1
0.3 0.15 0
-1000 0 1000
0.0084 0.58
DHCR24
0.8 0.4 0
-1000 0 1000
0.16 1
RPRD1A
0.5 0.25 0
-1000 0 1000
0.082 0.85
ENSG00000197585
0.3 0.15 0
-1000 0 1000
5.5e-06 0.48
POLR2G
0.8 0.4 0
-1000 0 1000
0.33 1.2
EFEMP2
0.3 0.15 0
-1000 0 1000
0.018 0.57
WASF2
0.5 0.25 0
-1000 0 1000
0.082 0.78
GLO1
0.8 0.4 0
-1000 0 1000
0.28 1.1
ERICH2
0.3 0.15 0
-1000 0 1000
0.00042 0.4
DDX46
0.5 0.25 0
-1000 0 1000
0.068 0.82
RNF44
0.4 0.2 0
-1000 0 1000
0.013 0.48
H1-3
0.6 0.3 0
-1000 0 1000
0.1 0.88
LDB2
0.5 0.25 0
-1000 0 1000
0.013 0.51
SORBS1
0.3 0.15 0
-1000 0 1000
0.0042 0.51
TXNDC5
0.6 0.3 0
-1000 0 1000
0.051 0.73
RBMS1
0.5 0.25 0
-1000 0 1000
0.06 0.72
ENSG00000254951
0.3 0.15 0
-1000 0 1000
1.7e-05 0.51
SLC1A5
0.6 0.3 0
-1000 0 1000
0.15 0.91
TRIP10
0.4 0.2 0
-1000 0 1000
0.036 0.65
MMP15
0.4 0.2 0
-1000 0 1000
0.00037 0.84
OSBPL9
0.5 0.25 0
-1000 0 1000
0.065 0.86
SNHG32
0.6 0.3 0
-1000 0 1000
0.22 1
CSNK1E
0.5 0.25 0
-1000 0 1000
0.13 0.77
UXT
0.8 0.4 0
-1000 0 1000
0.39 1.4
ENSG00000285238
0.6 0.3 0
-1000 0 1000
0.079 0.84
CNFN
0.4 0.2 0
-1000 0 1000
0.013 0.69
GNPDA1
0.4 0.2 0
-1000 0 1000
0.039 0.61
ABRACL
0.6 0.3 0
-1000 0 1000
0.15 1.1

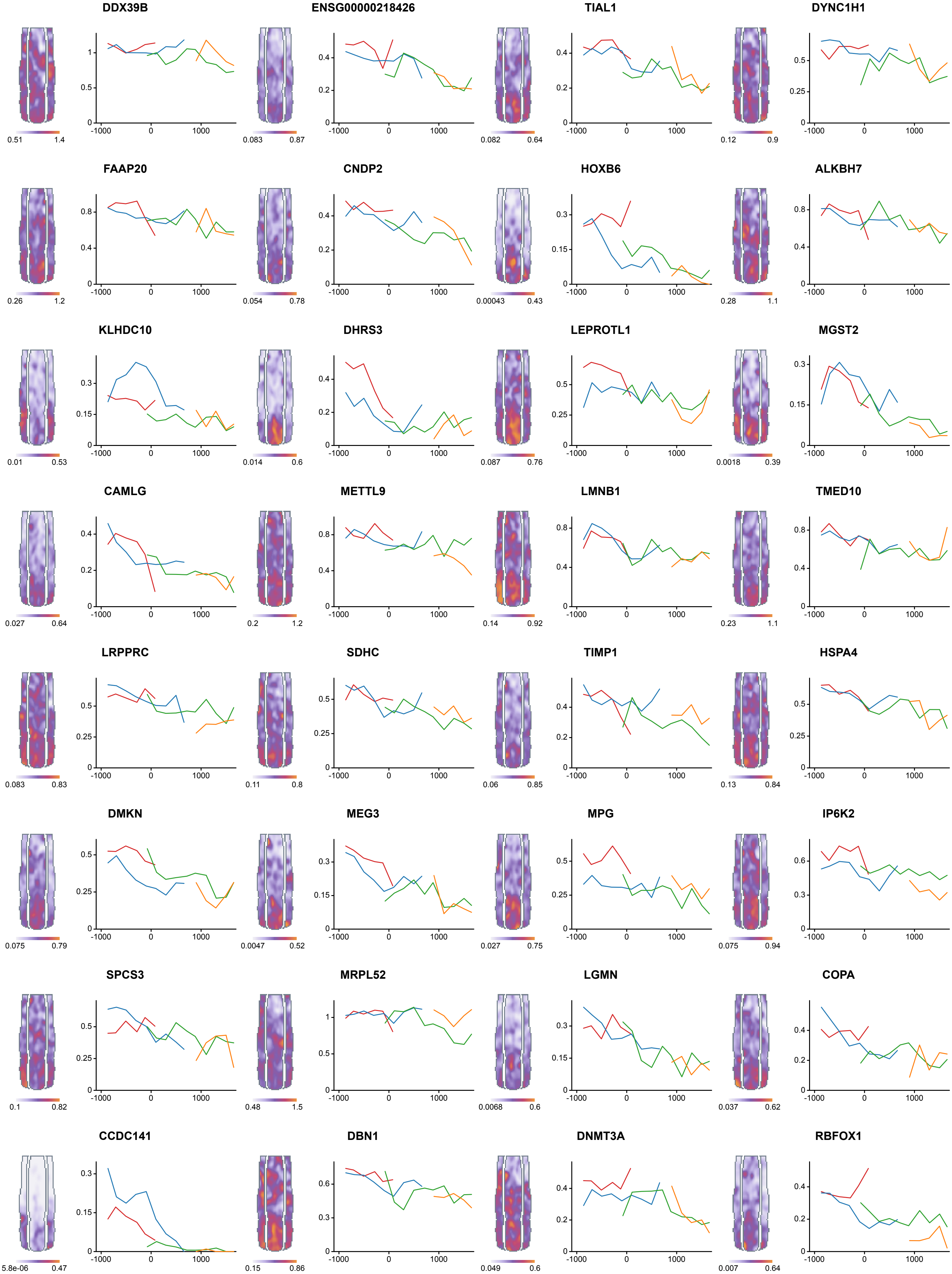

DDX39B
0.51 1.4
1 0.5 0
-1000 0 1000
ENSG00000218426
0.083 0.87
0.4 0.2 0
-1000 0 1000
TIAL1
0.082 0.64
0.4 0.2 0
-1000 0 1000
DYNC1H1
0.12 0.9
0.5 0.25 0
-1000 0 1000
FAAP20
0.26 1.2
0.8 0.4 0
-1000 0 1000
CNDP2
0.054 0.78
0.4 0.2 0
-1000 0 1000
HOXB6
0.00043 0.43
0.3 0.15 0
-1000 0 1000
ALKBH7
0.28 1.1
0.8 0.4 0
-1000 0 1000
KLHDC10
0.01 0.53
0.3 0.15 0
-1000 0 1000
DHRS3
0.014 0.6
0.4 0.2 0
-1000 0 1000
LEPROTL1
0.087 0.76
0.5 0.25 0
-1000 0 1000
MGST2
0.0018 0.39
0.3 0.15 0
-1000 0 1000
CAMLG
0.027 0.64
0.4 0.2 0
-1000 0 1000
METTL9
0.2 1.2
0.8 0.4 0
-1000 0 1000
LMNB1
0.14 0.92
0.8 0.4 0
-1000 0 1000
TMED10
0.23 1.1
0.8 0.4 0
-1000 0 1000
LRPPRC
0.083 0.83
0.5 0.25 0
-1000 0 1000
SDHC
0.11 0.8
0.5 0.25 0
-1000 0 1000
TIMP1
0.06 0.85
0.4 0.2 0
-1000 0 1000
HSPA4
0.13 0.84
0.5 0.25 0
-1000 0 1000
DMKN
0.075 0.79
0.5 0.25 0
-1000 0 1000
MEG3
0.0047 0.52
0.3 0.15 0
-1000 0 1000
MPG
0.027 0.75
0.5 0.25 0
-1000 0 1000
IP6K2
0.075 0.94
0.6 0.3 0
-1000 0 1000
SPCS3
0.1 0.82
0.5 0.25 0
-1000 0 1000
MRPL52
0.48 1.5
1 0.5 0
-1000 0 1000
LGMN
0.0068 0.6
0.3 0.15 0
-1000 0 1000
COPA
0.037 0.62
0.4 0.2 0
-1000 0 1000
CCDC141
5.8e-06 0.47
0.3 0.15 0
-1000 0 1000
DBN1
0.15 0.86
0.6 0.3 0
-1000 0 1000
DNMT3A
0.049 0.6
0.4 0.2 0
-1000 0 1000
RBFOX1
0.007 0.64
0.4 0.2 0
-1000 0 1000

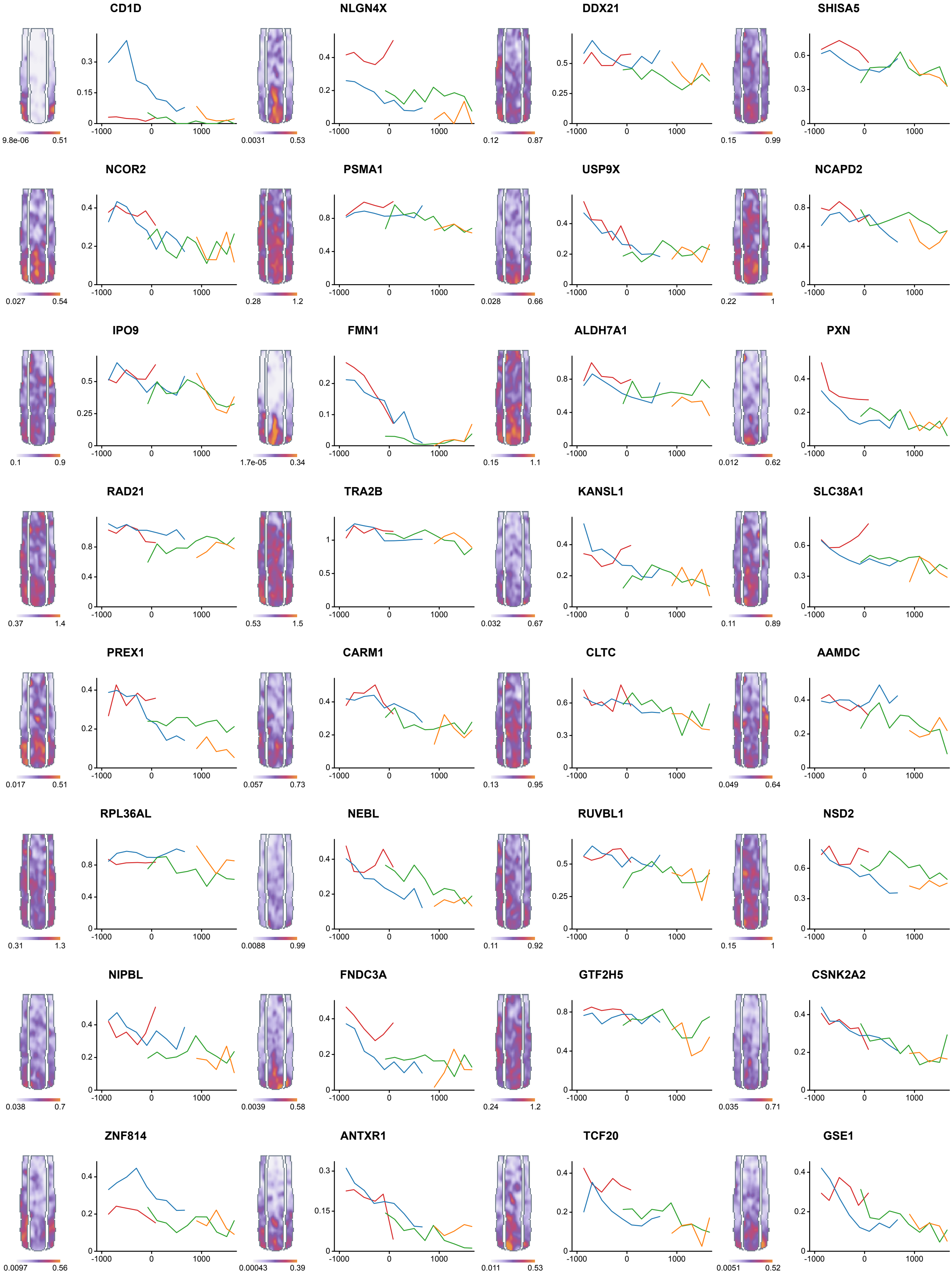

CD1D
0.3 0.15 0
-1000 0 1000
9.8e-06 0.51
NLGN4X
0.4 0.2 0
-1000 0 1000
0.0031 0.53
DDX21
0.5 0.25 0
-1000 0 1000
0.12 0.87
SHISA5
0.6 0.3 0
-1000 0 1000
0.15 0.99
NCOR2
0.4 0.2 0
-1000 0 1000
0.027 0.54
PSMA1
0.8 0.4 0
-1000 0 1000
0.28 1.2
USP9X
0.4 0.2 0
-1000 0 1000
0.028 0.66
NCAPD2
0.8 0.4 0
-1000 0 1000
0.22 1
IPO9
0.5 0.25 0
-1000 0 1000
0.1 0.9
FMN1
0.2 0.1 0
-1000 0 1000
1.7e-05 0.34
ALDH7A1
0.8 0.4 0
-1000 0 1000
0.15 1.1
PXN
0.4 0.2 0
-1000 0 1000
0.012 0.62
RAD21
0.8 0.4 0
-1000 0 1000
0.37 1.4
TRA2B
1 0.5 0
-1000 0 1000
0.53 1.5
KANSL1
0.4 0.2 0
-1000 0 1000
0.032 0.67
SLC38A1
0.6 0.3 0
-1000 0 1000
0.11 0.89
PREX1
0.4 0.2 0
-1000 0 1000
0.017 0.51
CARM1
0.4 0.2 0
-1000 0 1000
0.057 0.73
CLTC
0.6 0.3 0
-1000 0 1000
0.13 0.95
AAMDC
0.4 0.2 0
-1000 0 1000
0.049 0.64
RPL36AL
0.8 0.4 0
-1000 0 1000
0.31 1.3
NEBL
0.4 0.2 0
-1000 0 1000
0.0088 0.99
RUVBL1
0.5 0.25 0
-1000 0 1000
0.11 0.92
NSD2
0.6 0.3 0
-1000 0 1000
0.15 1
NIPBL
0.4 0.2 0
-1000 0 1000
0.038 0.7
FNDC3A
0.4 0.2 0
-1000 0 1000
0.0039 0.58
GTF2H5
0.8 0.4 0
-1000 0 1000
0.24 1.2
CSNK2A2
0.4 0.2 0
-1000 0 1000
0.035 0.71
ZNF814
0.4 0.2 0
-1000 0 1000
0.0097 0.56
ANTXR1
0.3 0.15 0
-1000 0 1000
0.00043 0.39
TCF20
0.4 0.2 0
-1000 0 1000
0.011 0.53
GSE1
0.4 0.2 0
-1000 0 1000
0.0051 0.52

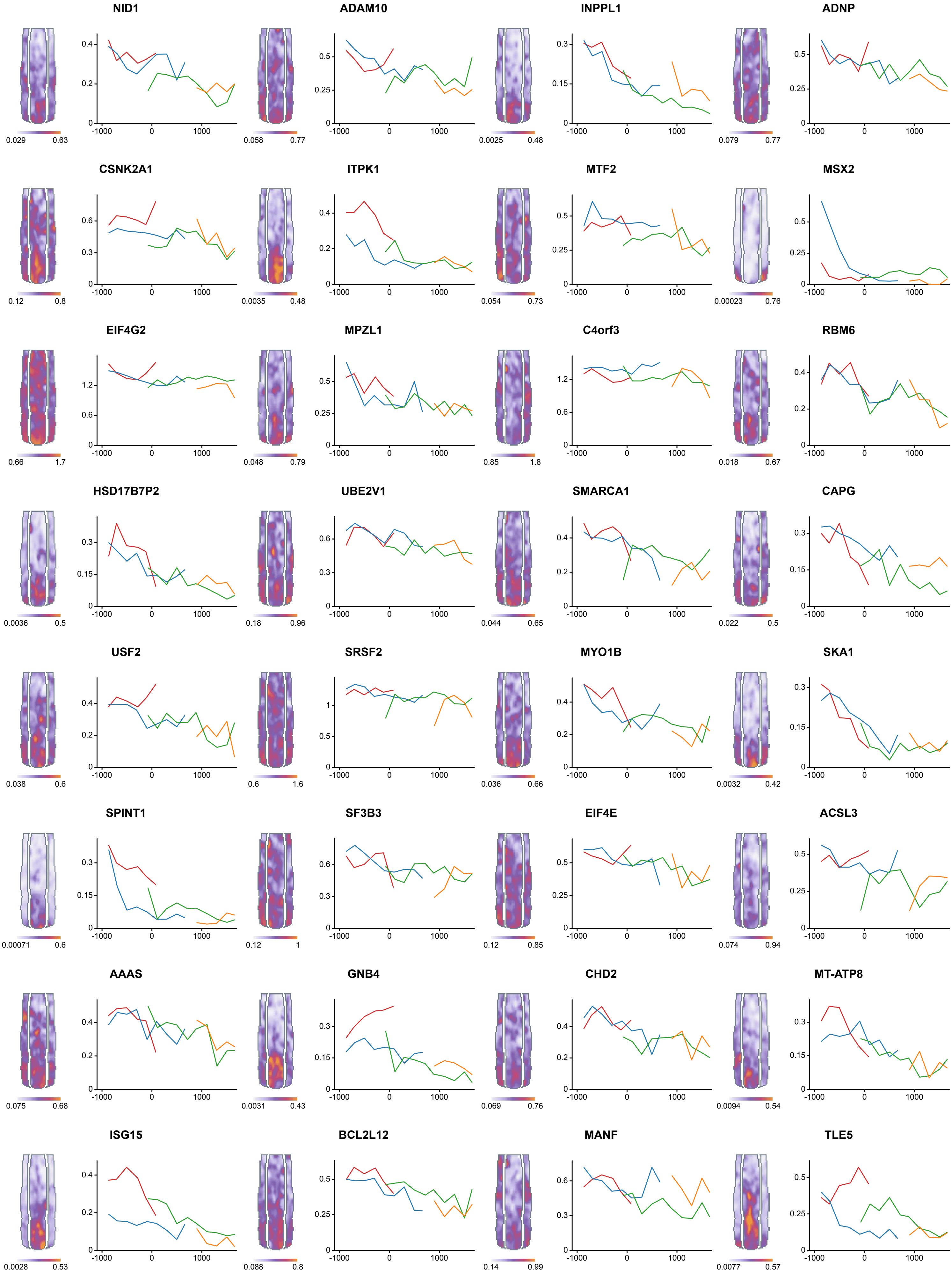

NID1
0.4 0.2 0
-1000 0 1000
0.029 0.63
ADAM10
0.5 0.25 0
-1000 0 1000
0.058 0.77
INPPL1
0.3 0.15 0
-1000 0 1000
0.0025 0.48
ADNP
0.5 0.25 0
-1000 0 1000
0.079 0.77
CSNK2A1
0.6 0.3 0
-1000 0 1000
0.12 0.8
ITPK1
0.4 0.2 0
-1000 0 1000
0.0035 0.48
MTF2
0.5 0.25 0
-1000 0 1000
0.054 0.73
MSX2
0.5 0.25 0
-1000 0 1000
0.00023 0.76
EIF4G2
1.2 0.6 0
-1000 0 1000
0.66 1.7
MPZL1
0.5 0.25 0
-1000 0 1000
0.048 0.79
C4orf3
1.2 0.6 0
-1000 0 1000
0.85 1.8
RBM6
0.4 0.2 0
-1000 0 1000
0.018 0.67
HSD17B7P2
0.3 0.15 0
-1000 0 1000
0.0036 0.5
UBE2V1
0.6 0.3 0
-1000 0 1000
0.18 0.96
SMARCA1
0.4 0.2 0
-1000 0 1000
0.044 0.65
CAPG
0.3 0.15 0
-1000 0 1000
0.022 0.5
USF2
0.4 0.2 0
-1000 0 1000
0.038 0.6
SRSF2
1 0.5 0
-1000 0 1000
0.6 1.6
MYO1B
0.4 0.2 0
-1000 0 1000
0.036 0.66
SKA1
0.3 0.15 0
-1000 0 1000
0.0032 0.42
SPINT1
0.3 0.15 0
-1000 0 1000
0.00071 0.6
SF3B3
0.6 0.3 0
-1000 0 1000
0.12 1
EIF4E
0.5 0.25 0
-1000 0 1000
0.12 0.85
ACSL3
0.5 0.25 0
-1000 0 1000
0.074 0.94
AAAS
0.4 0.2 0
-1000 0 1000
0.075 0.68
GNB4
0.3 0.15 0
-1000 0 1000
0.0031 0.43
CHD2
0.4 0.2 0
-1000 0 1000
0.069 0.76
MT-ATP8
0.3 0.15 0
-1000 0 1000
0.0094 0.54
ISG15
0.4 0.2 0
-1000 0 1000
0.0028 0.53
BCL2L12
0.5 0.25 0
-1000 0 1000
0.088 0.8
MANF
0.6 0.3 0
-1000 0 1000
0.14 0.99
TLE5
0.5 0.25 0
-1000 0 1000
0.0077 0.57

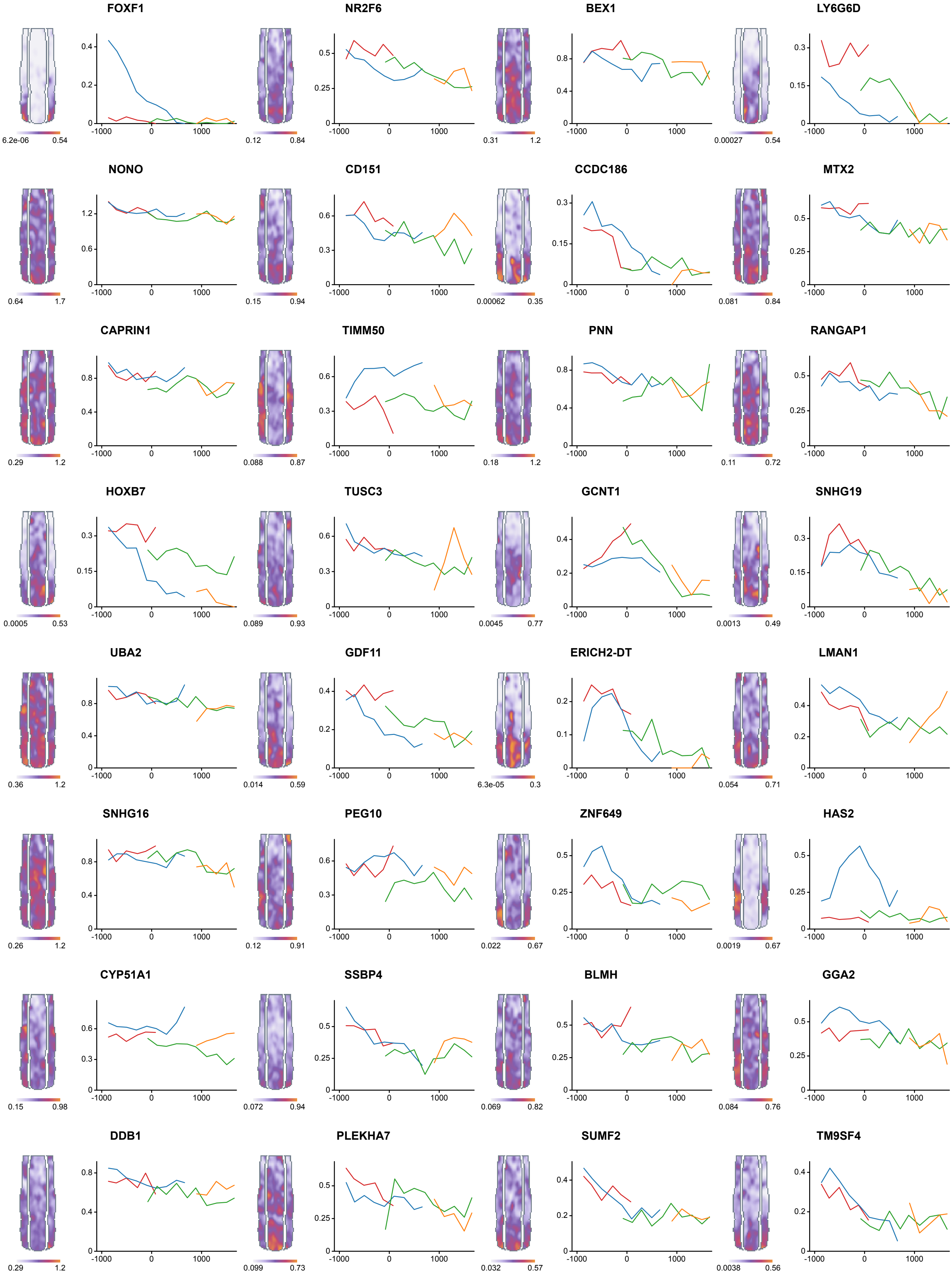

FOXF1
0.4 0.2 0
-1000 0 1000
6.2e-06 0.54
NR2F6
0.5 0.25 0
-1000 0 1000
0.12 0.84
BEX1
0.8 0.4 0
-1000 0 1000
0.31 1.2
LY6G6D
0.3 0.15 0
-1000 0 1000
0.00027 0.54
NONO
1.2 0.6 0
-1000 0 1000
0.64 1.7
CD151
0.6 0.3 0
-1000 0 1000
0.15 0.94
CCDC186
0.3 0.15 0
-1000 0 1000
0.00062 0.35
MTX2
0.5 0.25 0
-1000 0 1000
0.081 0.84
CAPRIN1
0.8 0.4 0
-1000 0 1000
0.29 1.2
TIMM50
0.6 0.3 0
-1000 0 1000
0.088 0.87
PNN
0.8 0.4 0
-1000 0 1000
0.18 1.2
RANGAP1
0.5 0.25 0
-1000 0 1000
0.11 0.72
HOXB7
0.3 0.15 0
-1000 0 1000
0.0005 0.53
TUSC3
0.6 0.3 0
-1000 0 1000
0.089 0.93
GCNT1
0.4 0.2 0
-1000 0 1000
0.0045 0.77
SNHG19
0.3 0.15 0
-1000 0 1000
0.0013 0.49
UBA2
0.8 0.4 0
-1000 0 1000
0.36 1.2
GDF11
0.4 0.2 0
-1000 0 1000
0.014 0.59
ERICH2-DT
0.2 0.1 0
-1000 0 1000
6.3e-05 0.3
LMAN1
0.4 0.2 0
-1000 0 1000
0.054 0.71
SNHG16
0.8 0.4 0
-1000 0 1000
0.26 1.2
PEG10
0.6 0.3 0
-1000 0 1000
0.12 0.91
ZNF649
0.5 0.25 0
-1000 0 1000
0.022 0.67
HAS2
0.5 0.25 0
-1000 0 1000
0.0019 0.67
CYP51A1
0.6 0.3 0
-1000 0 1000
0.15 0.98
SSBP4
0.5 0.25 0
-1000 0 1000
0.072 0.94
BLMH
0.5 0.25 0
-1000 0 1000
0.069 0.82
GGA2
0.5 0.25 0
-1000 0 1000
0.084 0.76
DDB1
0.8 0.4 0
-1000 0 1000
0.29 1.2
PLEKHA7
0.5 0.25 0
-1000 0 1000
0.099 0.73
SUMF2
0.4 0.2 0
-1000 0 1000
0.032 0.57
TM9SF4
0.4 0.2 0
-1000 0 1000
0.0038 0.56

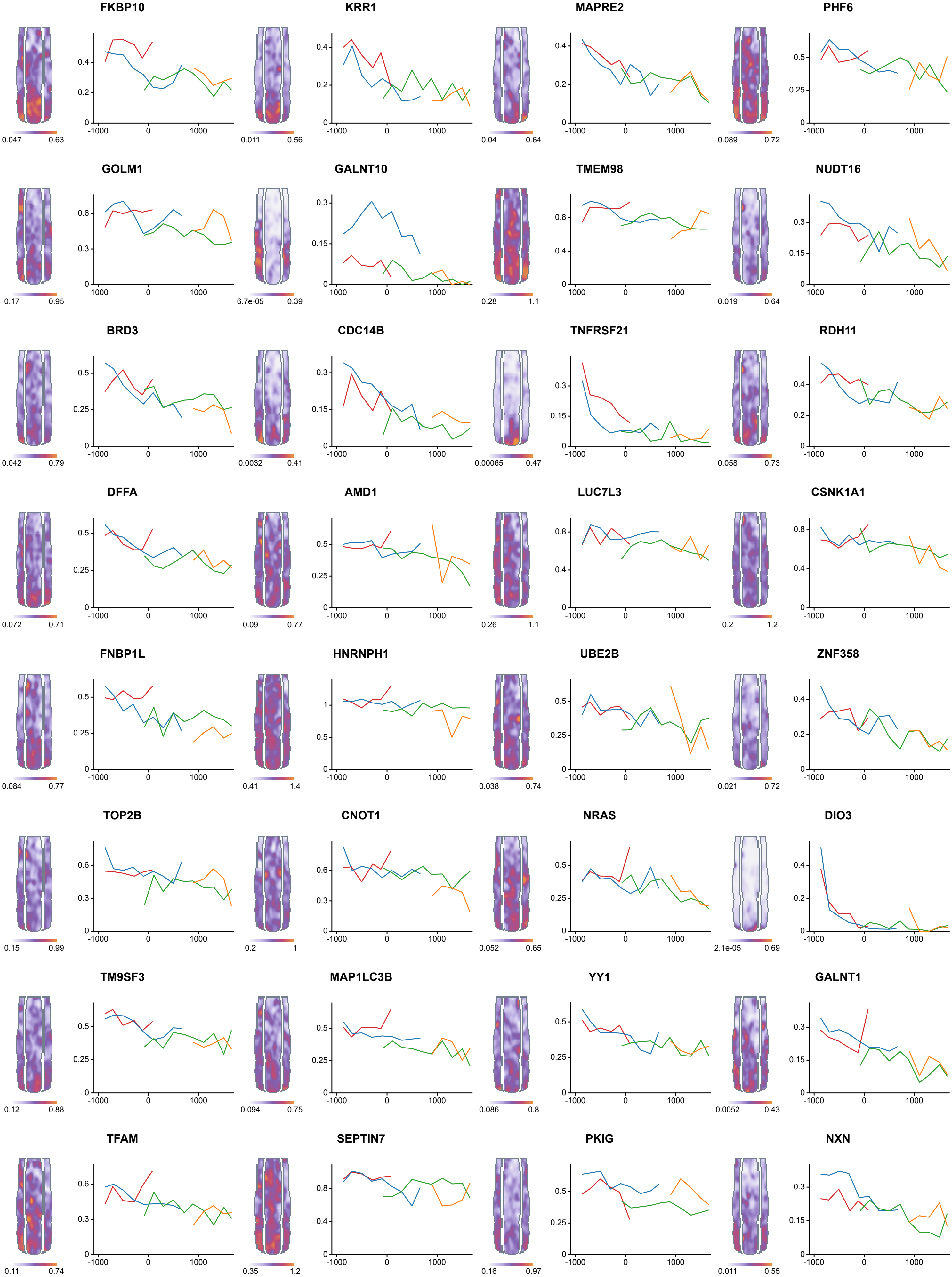

FKBP10
0.4 0.2 0
-1000 0 1000
0.047 0.63
KRR1
0.4 0.2 0
-1000 0 1000
0.011 0.56
MAPRE2
0.4 0.2 0
-1000 0 1000
0.04 0.64
PHF6
0.5 0.25 0
-1000 0 1000
0.089 0.72
GOLM1
0.6 0.3 0
-1000 0 1000
0.17 0.95
GALNT10
0.3 0.15 0
-1000 0 1000
6.7e-05 0.39
TMEM98
0.8 0.4 0
-1000 0 1000
0.28 1.1
NUDT16
0.3 0.15 0
-1000 0 1000
0.019 0.64
BRD3
0.5 0.25 0
-1000 0 1000
0.042 0.79
CDC14B
0.3 0.15 0
-1000 0 1000
0.0032 0.41
TNFRSF21
0.3 0.15 0
-1000 0 1000
0.00065 0.47
RDH11
0.4 0.2 0
-1000 0 1000
0.058 0.73
DFFA
0.5 0.25 0
-1000 0 1000
0.072 0.71
AMD1
0.5 0.25 0
-1000 0 1000
0.09 0.77
LUC7L3
0.8 0.4 0
-1000 0 1000
0.26 1.1
CSNK1A1
0.8 0.4 0
-1000 0 1000
0.2 1.2
FNBP1L
0.5 0.25 0
-1000 0 1000
0.084 0.77
HNRNPH1
1 0.5 0
-1000 0 1000
0.41 1.4
UBE2B
0.5 0.25 0
-1000 0 1000
0.038 0.74
ZNF358
0.4 0.2 0
-1000 0 1000
0.021 0.72
TOP2B
0.6 0.3 0
-1000 0 1000
0.15 0.99
CNOT1
0.6 0.3 0
-1000 0 1000
0.2 1
NRAS
0.5 0.25 0
-1000 0 1000
0.052 0.65
DIO3
0.4 0.2 0
-1000 0 1000
2.1e-05 0.69
TM9SF3
0.5 0.25 0
-1000 0 1000
0.12 0.88
MAP1LC3B
0.5 0.25 0
-1000 0 1000
0.094 0.75
YY1
0.5 0.25 0
-1000 0 1000
0.086 0.8
GALNT1
0.3 0.15 0
-1000 0 1000
0.0052 0.43
TFAM
0.6 0.3 0
-1000 0 1000
0.11 0.74
SEPTIN7
0.8 0.4 0
-1000 0 1000
0.35 1.2
PKIG
0.5 0.25 0
-1000 0 1000
0.16 0.97
NXN
0.3 0.15 0
-1000 0 1000
0.011 0.55

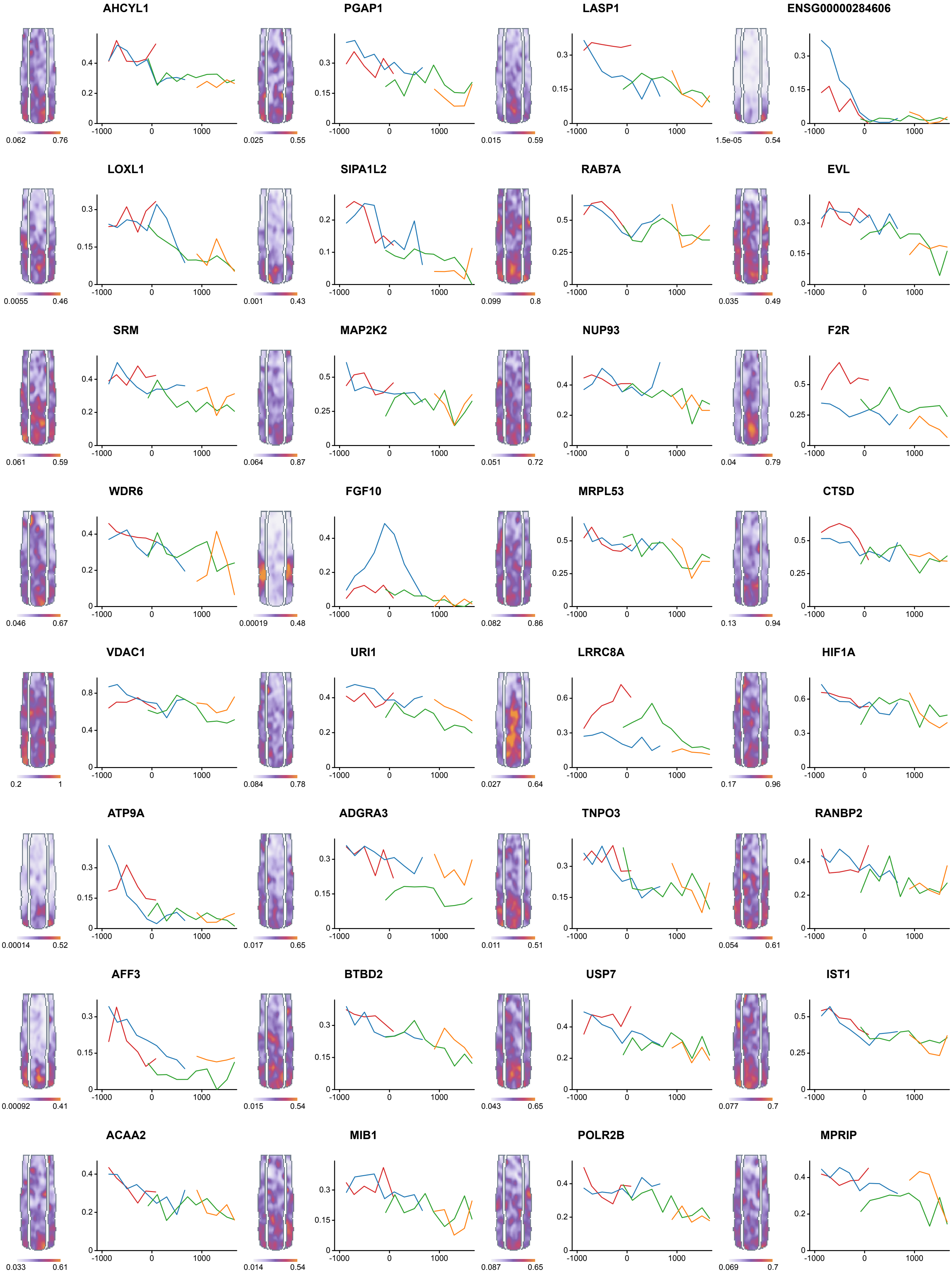

AHCYL1
0.4
0.2
0
-1000 0 1000
0.062 0.76
PGAP1
0.3
0.15
0
-1000 0 1000
0.025 0.55
LASP1
0.3
0.15
0
-1000 0 1000
0.015 0.59
ENSG00000284606
0.3
0.15
0
-1000 0 1000
1.5e-05 0.54
LOXL1
0.3
0.15
0
-1000 0 1000
0.0055 0.46
SIPA1L2
0.2
0.1
0
-1000 0 1000
0.001 0.43
RAB7A
0.5
0.25
0
-1000 0 1000
0.099 0.8
EVL
0.3
0.15
0
-1000 0 1000
0.035 0.49
SRM
0.4
0.2
0
-1000 0 1000
0.061 0.59
MAP2K2
0.5
0.25
0
-1000 0 1000
0.064 0.87
NUP93
0.4
0.2
0
-1000 0 1000
0.051 0.72
F2R
0.5
0.25
0
-1000 0 1000
0.04 0.79
WDR6
0.4
0.2
0
-1000 0 1000
0.046 0.67
FGF10
0.4
0.2
0
-1000 0 1000
0.00019 0.48
MRPL53
0.5
0.25
0
-1000 0 1000
0.082 0.86
CTSD
0.5
0.25
0
-1000 0 1000
0.13 0.94
VDAC1
0.8
0.4
0
-1000 0 1000
0.2 1
URI1
0.4
0.2
0
-1000 0 1000
0.084 0.78
LRRC8A
0.6
0.3
0
-1000 0 1000
0.027 0.64
HIF1A
0.6
0.3
0
-1000 0 1000
0.17 0.96
ATP9A
0.3
0.15
0
-1000 0 1000
0.00014 0.52
ADGRA3
0.3
0.15
0
-1000 0 1000
0.017 0.65
TNPO3
0.3
0.15
0
-1000 0 1000
0.011 0.51
RANBP2
0.4
0.2
0
-1000 0 1000
0.054 0.61
AFF3
0.3
0.15
0
-1000 0 1000
0.00092 0.41
BTBD2
0.3
0.15
0
-1000 0 1000
0.015 0.54
USP7
0.4
0.2
0
-1000 0 1000
0.043 0.65
IST1
0.5
0.25
0
-1000 0 1000
0.077 0.7
ACAA2
0.4
0.2
0
-1000 0 1000
0.033 0.61
MIB1
0.3
0.15
0
-1000 0 1000
0.014 0.54
POLR2B
0.4
0.2
0
-1000 0 1000
0.087 0.65
MPRIP
0.4
0.2
0
-1000 0 1000
0.069 0.7

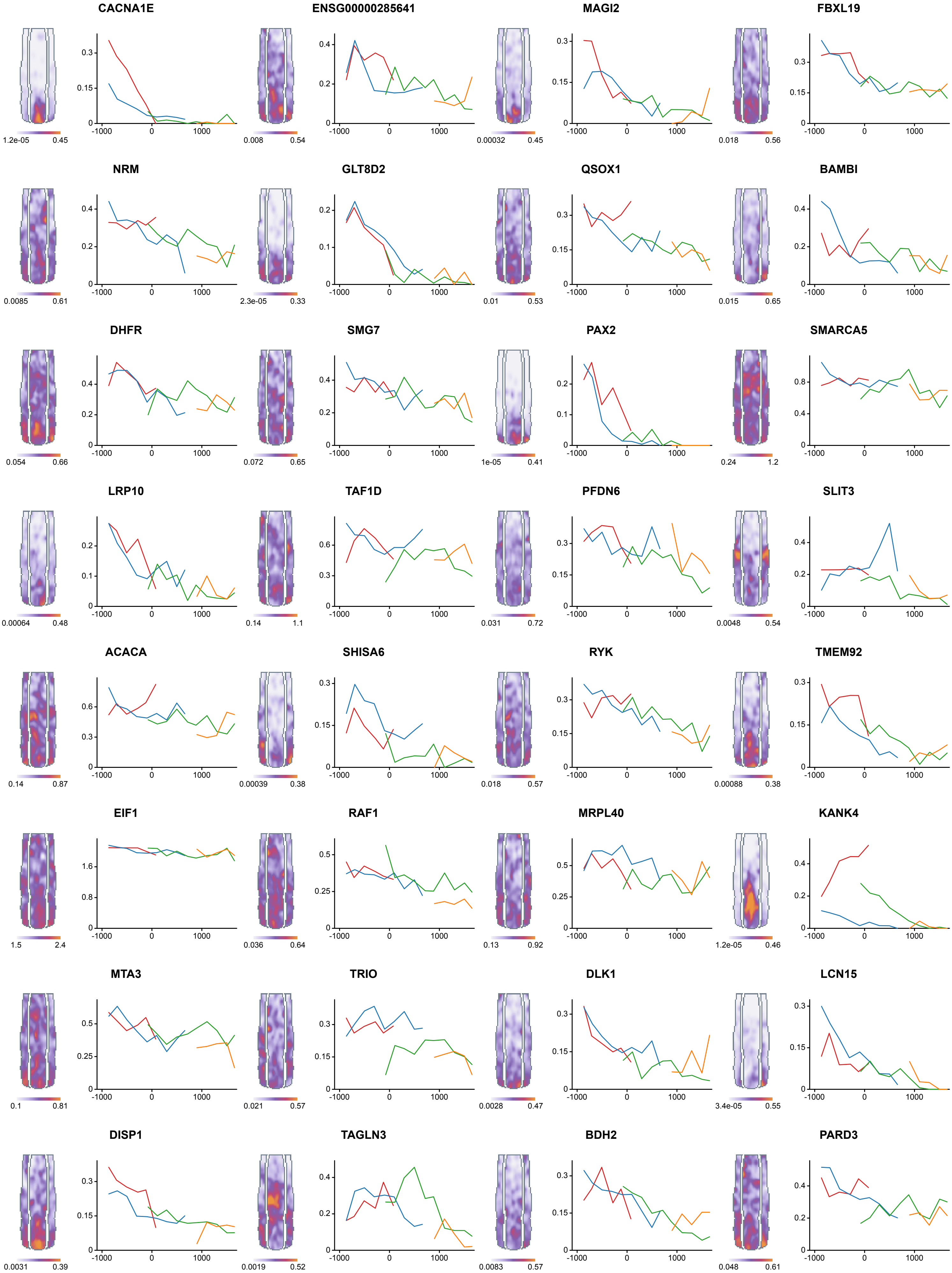

CACNA1E
0.3
0.15
0
-1000 0 1000
1.2e-05 0.45
ENSG00000285641
0.4
0.2
0
-1000 0 1000
0.008 0.54
MAGI2
0.3
0.15
0
-1000 0 1000
0.00032 0.45
FBXL19
0.3
0.15
0
-1000 0 1000
0.018 0.56
NRM
0.4
0.2
0
-1000 0 1000
0.0085 0.61
GLT8D2
0.2
0.1
0
-1000 0 1000
2.3e-05 0.33
QSOX1
0.3
0.15
0
-1000 0 1000
0.01 0.53
BAMBI
0.4
0.2
0
-1000 0 1000
0.015 0.65
DHFR
0.4
0.2
0
-1000 0 1000
0.054 0.66
SMG7
0.4
0.2
0
-1000 0 1000
0.072 0.65
PAX2
0.2
0.1
0
-1000 0 1000
1e-05 0.41
SMARCA5
0.8
0.4
0
-1000 0 1000
0.24 1.2
LRP10
0.2
0.1
0
-1000 0 1000
0.00064 0.48
TAF1D
0.6
0.3
0
-1000 0 1000
0.14 1.1
PFDN6
0.3
0.15
0
-1000 0 1000
0.031 0.72
SLIT3
0.4
0.2
0
-1000 0 1000
0.0048 0.54
ACACA
0.6
0.3
0
-1000 0 1000
0.14 0.87
SHISA6
0.3
0.15
0
-1000 0 1000
0.00039 0.38
RYK
0.3
0.15
0
-1000 0 1000
0.018 0.57
TMEM92
0.3
0.15
0
-1000 0 1000
0.00088 0.38
EIF1
1.6
0.8
0
-1000 0 1000
1.5 2.4
RAF1
0.5
0.25
0
-1000 0 1000
0.036 0.64
MRPL40
0.5
0.25
0
-1000 0 1000
0.13 0.92
KANK4
0.4
0.2
0
-1000 0 1000
1.2e-05 0.46
MTA3
0.5
0.25
0
-1000 0 1000
0.1 0.81
TRIO
0.3
0.15
0
-1000 0 1000
0.021 0.57
DLK1
0.3
0.15
0
-1000 0 1000
0.0028 0.47
LCN15
0.3
0.15
0
-1000 0 1000
3.4e-05 0.55
DISP1
0.3
0.15
0
-1000 0 1000
0.0031 0.39
TAGLN3
0.4
0.2
0
-1000 0 1000
0.0019 0.52
BDH2
0.3
0.15
0
-1000 0 1000
0.0083 0.57
PARD3
0.4
0.2
0
-1000 0 1000
0.048 0.61

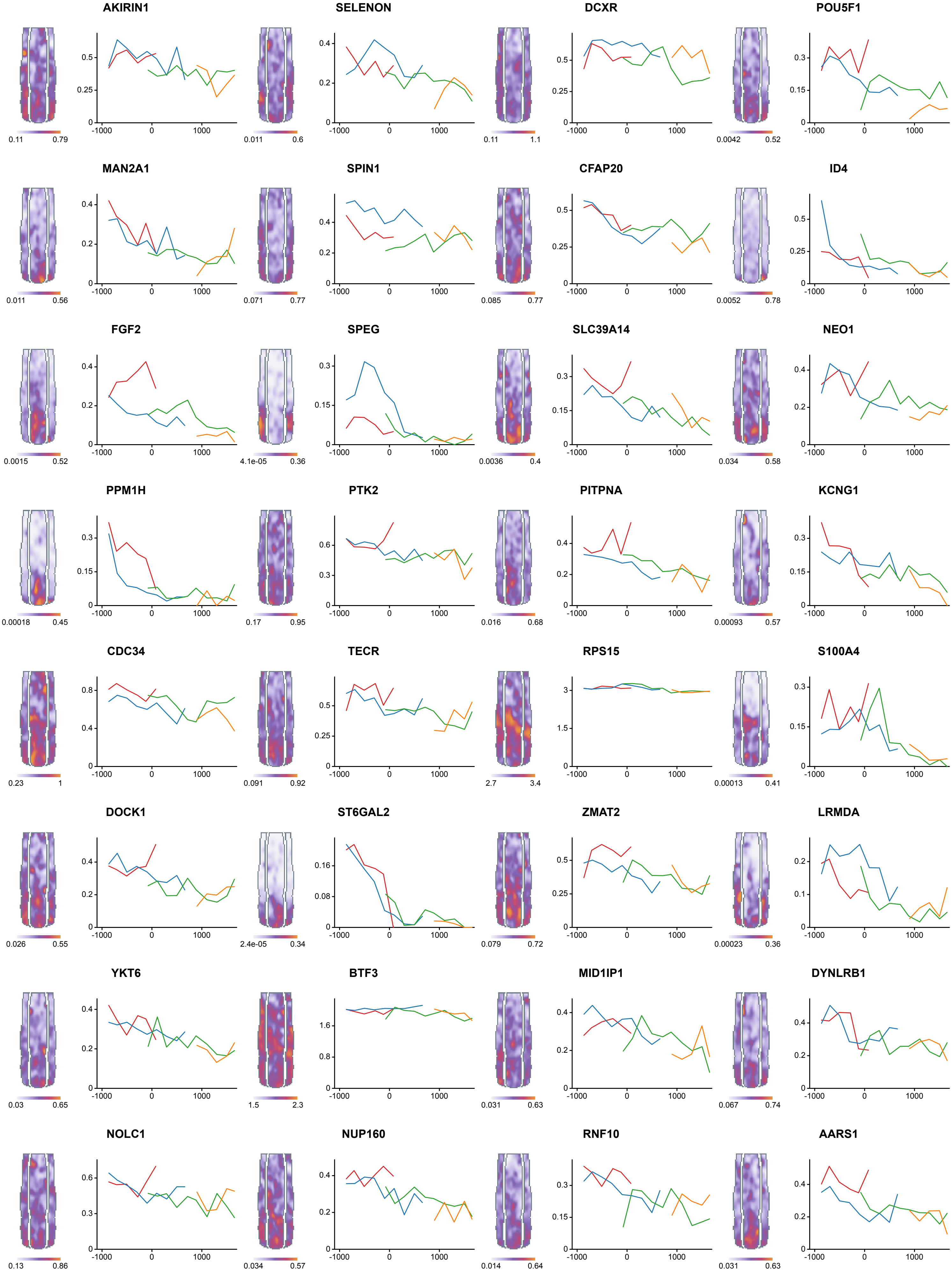

AKIRIN1
0.5 0.25 0
-1000 0 1000
0.11 0.79
SELENON
0.4 0.2 0
-1000 0 1000
0.011 0.6
DCXR
0.5 0.25 0
-1000 0 1000
0.11 1.1
POU5F1
0.3 0.15 0
-1000 0 1000
0.0042 0.52
MAN2A1
0.4 0.2 0
-1000 0 1000
0.011 0.56
SPIN1
0.4 0.2 0
-1000 0 1000
0.071 0.77
CFAP20
0.5 0.25 0
-1000 0 1000
0.085 0.77
ID4
0.5 0.25 0
-1000 0 1000
0.0052 0.78
FGF2
0.4 0.2 0
-1000 0 1000
0.0015 0.52
SPEG
0.3 0.15 0
-1000 0 1000
4.1e-05 0.36
SLC39A14
0.3 0.15 0
-1000 0 1000
0.0036 0.4
NEO1
0.4 0.2 0
-1000 0 1000
0.034 0.58
PPM1H
0.3 0.15 0
-1000 0 1000
0.00018 0.45
PTK2
0.6 0.3 0
-1000 0 1000
0.17 0.95
PITPNA
0.4 0.2 0
-1000 0 1000
0.016 0.68
KCNG1
0.3 0.15 0
-1000 0 1000
0.00093 0.57
CDC34
0.8 0.4 0
-1000 0 1000
0.23 1
TECR
0.5 0.25 0
-1000 0 1000
0.091 0.92
RPS15
3 1.5 0
-1000 0 1000
2.7 3.4
S100A4
0.3 0.15 0
-1000 0 1000
0.00013 0.41
DOCK1
0.4 0.2 0
-1000 0 1000
0.026 0.55
ST6GAL2
0.16 0.08 0
-1000 0 1000
2.4e-05 0.34
ZMAT2
0.5 0.25 0
-1000 0 1000
0.079 0.72
LRMDA
0.2 0.1 0
-1000 0 1000
0.00023 0.36
YKT6
0.4 0.2 0
-1000 0 1000
0.03 0.65
BTF3
1.6 0.8 0
-1000 0 1000
1.5 2.3
MID1IP1
0.4 0.2 0
-1000 0 1000
0.031 0.63
DYNLRB1
0.4 0.2 0
-1000 0 1000
0.067 0.74
NOLC1
0.6 0.3 0
-1000 0 1000
0.13 0.86
NUP160
0.4 0.2 0
-1000 0 1000
0.034 0.57
RNF10
0.3 0.15 0
-1000 0 1000
0.014 0.64
AARS1
0.4 0.2 0
-1000 0 1000
0.031 0.63

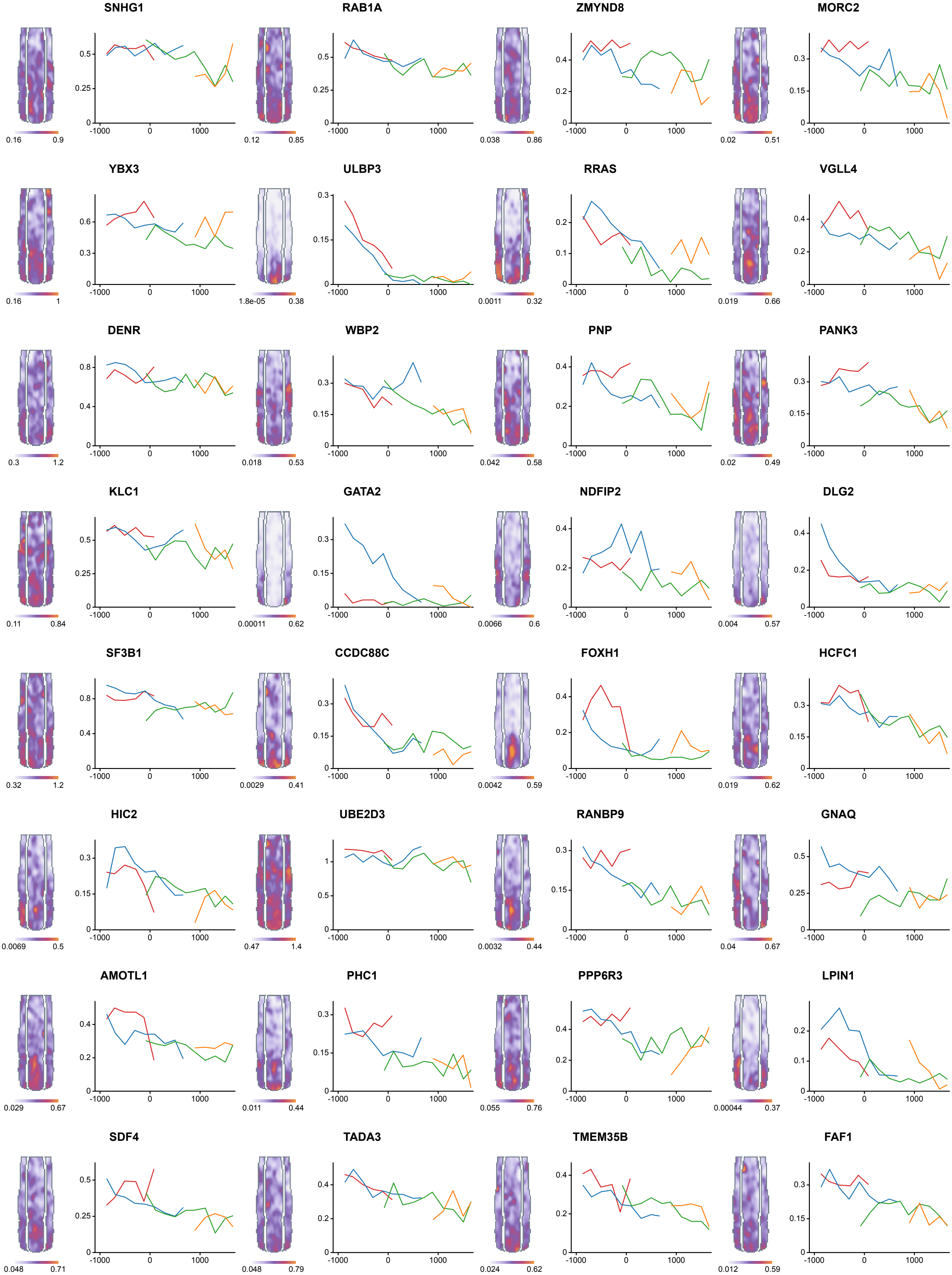

SNHG1
0.5
0.25
0
-1000 0 1000
0.16 0.9

RAB1A
0.5
0.25
0
-1000 0 1000
0.12 0.85

ZMYND8
0.4
0.2
0
-1000 0 1000
0.038 0.86

MORC2
0.3
0.15
0
-1000 0 1000
0.02 0.51

YBX3
0.6
0.3
0
-1000 0 1000
0.16 1

ULBP3
0.3
0.15
0
-1000 0 1000
1.8e-05 0.38

RRAS
0.2
0.1
0
-1000 0 1000
0.0011 0.32

VGLL4
0.4
0.2
0
-1000 0 1000
0.019 0.66

DENR
0.8
0.4
0
-1000 0 1000
0.3 1.2

WBP2
0.3
0.15
0
-1000 0 1000
0.018 0.53

PNP
0.4
0.2
0
-1000 0 1000
0.042 0.58

PANK3
0.3
0.15
0
-1000 0 1000
0.02 0.49

KLC1
0.5
0.25
0
-1000 0 1000
0.11 0.84

GATA2
0.3
0.15
0
-1000 0 1000
0.00011 0.62

NDFIP2
0.4
0.2
0
-1000 0 1000
0.0066 0.6

DLG2
0.4
0.2
0
-1000 0 1000
0.004 0.57

SF3B1
0.8
0.4
0
-1000 0 1000
0.32 1.2

CCDC88C
0.3
0.15
0
-1000 0 1000
0.0029 0.41

FOXH1
0.4
0.2
0
-1000 0 1000
0.0042 0.59

HCFC1
0.3
0.15
0
-1000 0 1000
0.019 0.62

HIC2
0.3
0.15
0
-1000 0 1000
0.0069 0.5

UBE2D3
1
0.5
0
-1000 0 1000
0.47 1.4

RANBP9
0.3
0.15
0
-1000 0 1000
0.0032 0.44

GNAQ
0.5
0.25
0
-1000 0 1000
0.04 0.67

AMOTL1
0.4
0.2
0
-1000 0 1000
0.029 0.67

PHC1
0.3
0.15
0
-1000 0 1000
0.011 0.44

PPP6R3
0.4
0.2
0
-1000 0 1000
0.055 0.76

LPIN1
0.2
0.1
0
-1000 0 1000
0.00044 0.37

SDF4
0.5
0.25
0
-1000 0 1000
0.048 0.71

TADA3
0.4
0.2
0
-1000 0 1000
0.048 0.79

TMEM35B
0.4
0.2
0
-1000 0 1000
0.024 0.62

FAF1
0.3
0.15
0
-1000 0 1000
0.012 0.59

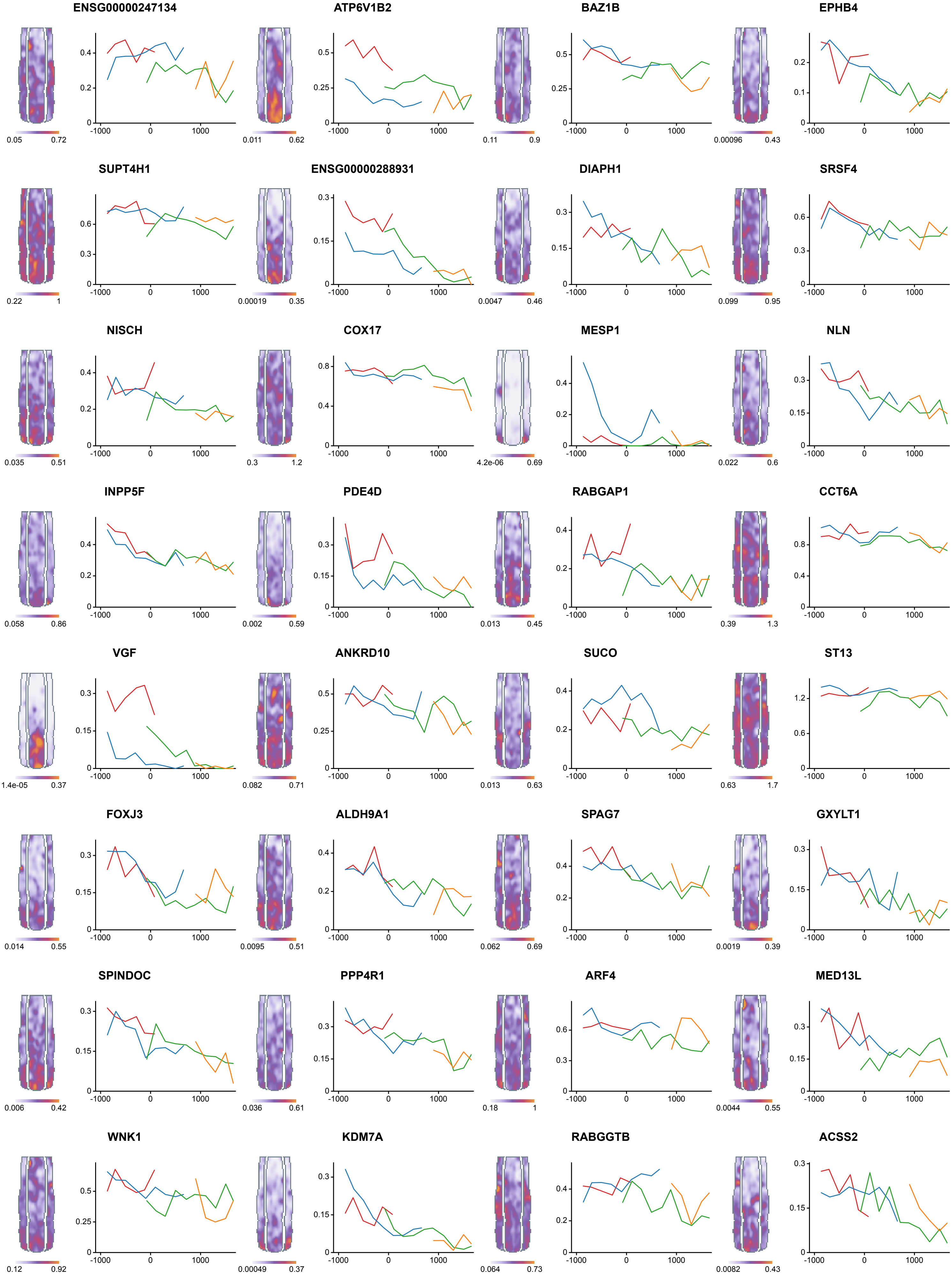

ENSG00000247134
0.4 0.2 0
-1000 0 1000
0.05 0.72
ATP6V1B2
0.5 0.25 0
-1000 0 1000
0.011 0.62
BAZ1B
0.5 0.25 0
-1000 0 1000
0.11 0.9
EPHB4
0.2 0.1 0
-1000 0 1000
0.00096 0.43
SUPT4H1
0.6 0.3 0
-1000 0 1000
0.22 1
ENSG00000288931
0.3 0.15 0
-1000 0 1000
0.00019 0.35
DIAPH1
0.3 0.15 0
-1000 0 1000
0.0047 0.46
SRSF4
0.6 0.3 0
-1000 0 1000
0.099 0.95
NISCH
0.4 0.2 0
-1000 0 1000
0.035 0.51
COX17
0.8 0.4 0
-1000 0 1000
0.3 1.2
MESP1
0.4 0.2 0
-1000 0 1000
4.2e-06 0.69
NLN
0.3 0.15 0
-1000 0 1000
0.022 0.6
INPP5F
0.4 0.2 0
-1000 0 1000
0.058 0.86
PDE4D
0.3 0.15 0
-1000 0 1000
0.002 0.59
RABGAP1
0.4 0.2 0
-1000 0 1000
0.013 0.45
CCT6A
0.8 0.4 0
-1000 0 1000
0.39 1.3
VGF
0.3 0.15 0
-1000 0 1000
1.4e-05 0.37
ANKRD10
0.5 0.25 0
-1000 0 1000
0.082 0.71
SUCO
0.4 0.2 0
-1000 0 1000
0.013 0.63
ST13
1.2 0.6 0
-1000 0 1000
0.63 1.7
FOXJ3
0.3 0.15 0
-1000 0 1000
0.014 0.55
ALDH9A1
0.4 0.2 0
-1000 0 1000
0.0095 0.51
SPAG7
0.4 0.2 0
-1000 0 1000
0.062 0.69
GXYLT1
0.3 0.15 0
-1000 0 1000
0.0019 0.39
SPINDOC
0.3 0.15 0
-1000 0 1000
0.006 0.42
PPP4R1
0.3 0.15 0
-1000 0 1000
0.036 0.61
ARF4
0.6 0.3 0
-1000 0 1000
0.18 1
MED13L
0.3 0.15 0
-1000 0 1000
0.0044 0.55
WNK1
0.5 0.25 0
-1000 0 1000
0.12 0.92
KDM7A
0.3 0.15 0
-1000 0 1000
0.00049 0.37
RABGGTB
0.4 0.2 0
-1000 0 1000
0.064 0.73
ACSS2
0.3 0.15 0
-1000 0 1000
0.0082 0.43

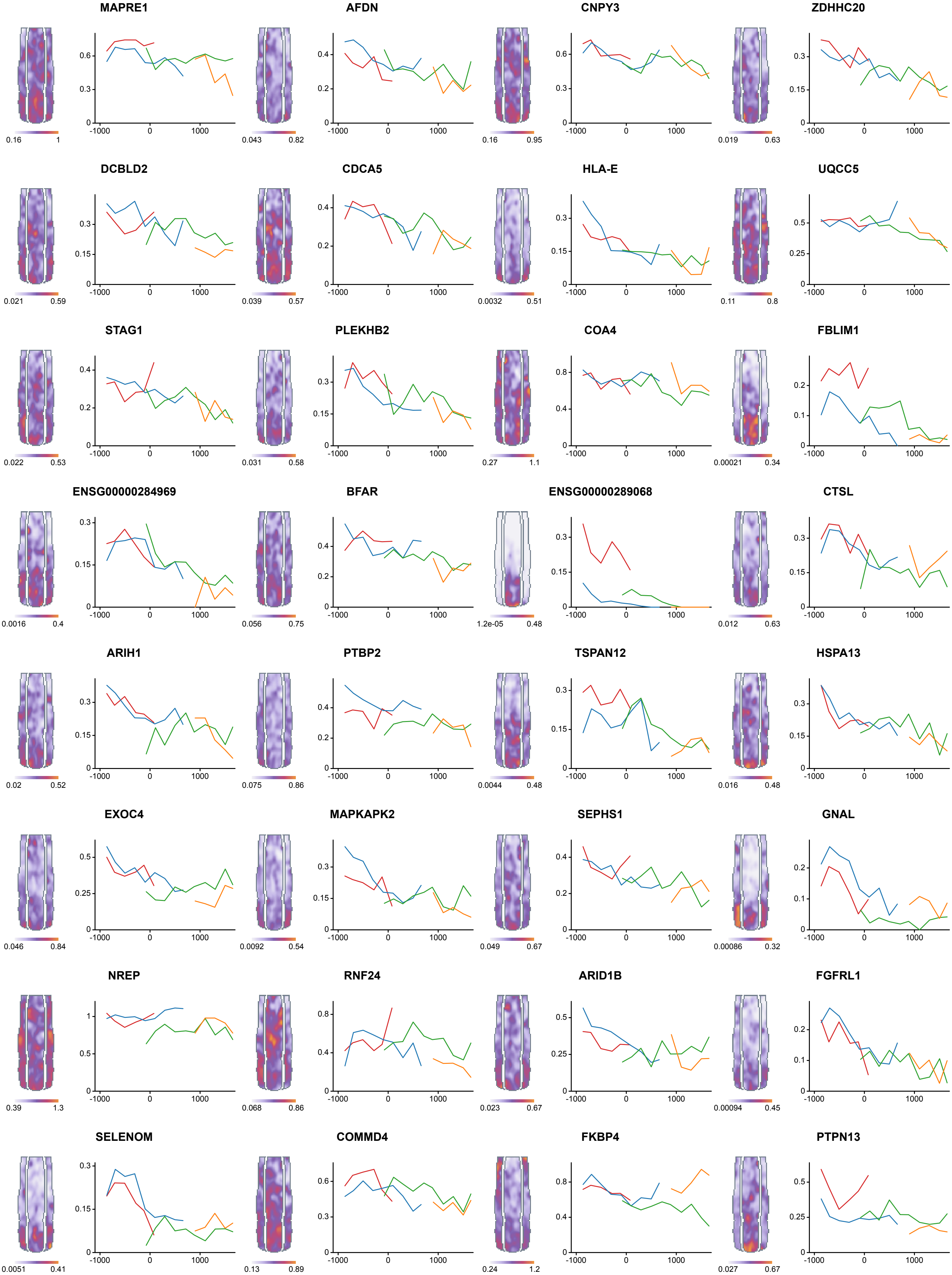

MAPRE1
0.6 0.3 0
-1000 0 1000
0.16 1

AFDN
0.4 0.2 0
-1000 0 1000
0.043 0.82

CNPY3
0.6 0.3 0
-1000 0 1000
0.16 0.95

ZDHHC20
0.3 0.15 0
-1000 0 1000
0.019 0.63

DCBLD2
0.3 0.15 0
-1000 0 1000
0.021 0.59

CDCA5
0.4 0.2 0
-1000 0 1000
0.039 0.57

HLA-E
0.3 0.15 0
-1000 0 1000
0.0032 0.51

UQCC5
0.5 0.25 0
-1000 0 1000
0.11 0.8

STAG1
0.4 0.2 0
-1000 0 1000
0.022 0.53

PLEKHB2
0.3 0.15 0
-1000 0 1000
0.031 0.58

COA4
0.8 0.4 0
-1000 0 1000
0.27 1.1

FBLIM1
0.2 0.1 0
-1000 0 1000
0.00021 0.34

ENSG00000284969
0.3 0.15 0
-1000 0 1000
0.0016 0.4

BFAR
0.4 0.2 0
-1000 0 1000
0.056 0.75

ENSG00000289068
0.3 0.15 0
-1000 0 1000
1.2e-05 0.48

CTSL
0.3 0.15 0
-1000 0 1000
0.012 0.63

ARIH1
0.3 0.15 0
-1000 0 1000
0.02 0.52

PTBP2
0.4 0.2 0
-1000 0 1000
0.075 0.86

TSPAN12
0.3 0.15 0
-1000 0 1000
0.0044 0.48

HSPA13
0.3 0.15 0
-1000 0 1000
0.016 0.48

EXOC4
0.5 0.25 0
-1000 0 1000
0.046 0.84

MAPKAPK2
0.3 0.15 0
-1000 0 1000
0.0092 0.54

SEPHS1
0.4 0.2 0
-1000 0 1000
0.049 0.67

GNAL
0.2 0.1 0
-1000 0 1000
0.00086 0.32

NREP
1 0.5 0
-1000 0 1000
0.39 1.3

RNF24
0.8 0.4 0
-1000 0 1000
0.068 0.86

ARID1B
0.5 0.25 0
-1000 0 1000
0.023 0.67

FGFRL1
0.2 0.1 0
-1000 0 1000
0.00094 0.45

SELENOM
0.3 0.15 0
-1000 0 1000
0.0051 0.41

COMMD4
0.6 0.3 0
-1000 0 1000
0.13 0.89

FKBP4
0.8 0.4 0
-1000 0 1000
0.24 1.2

PTPN13
0.5 0.25 0
-1000 0 1000
0.027 0.67

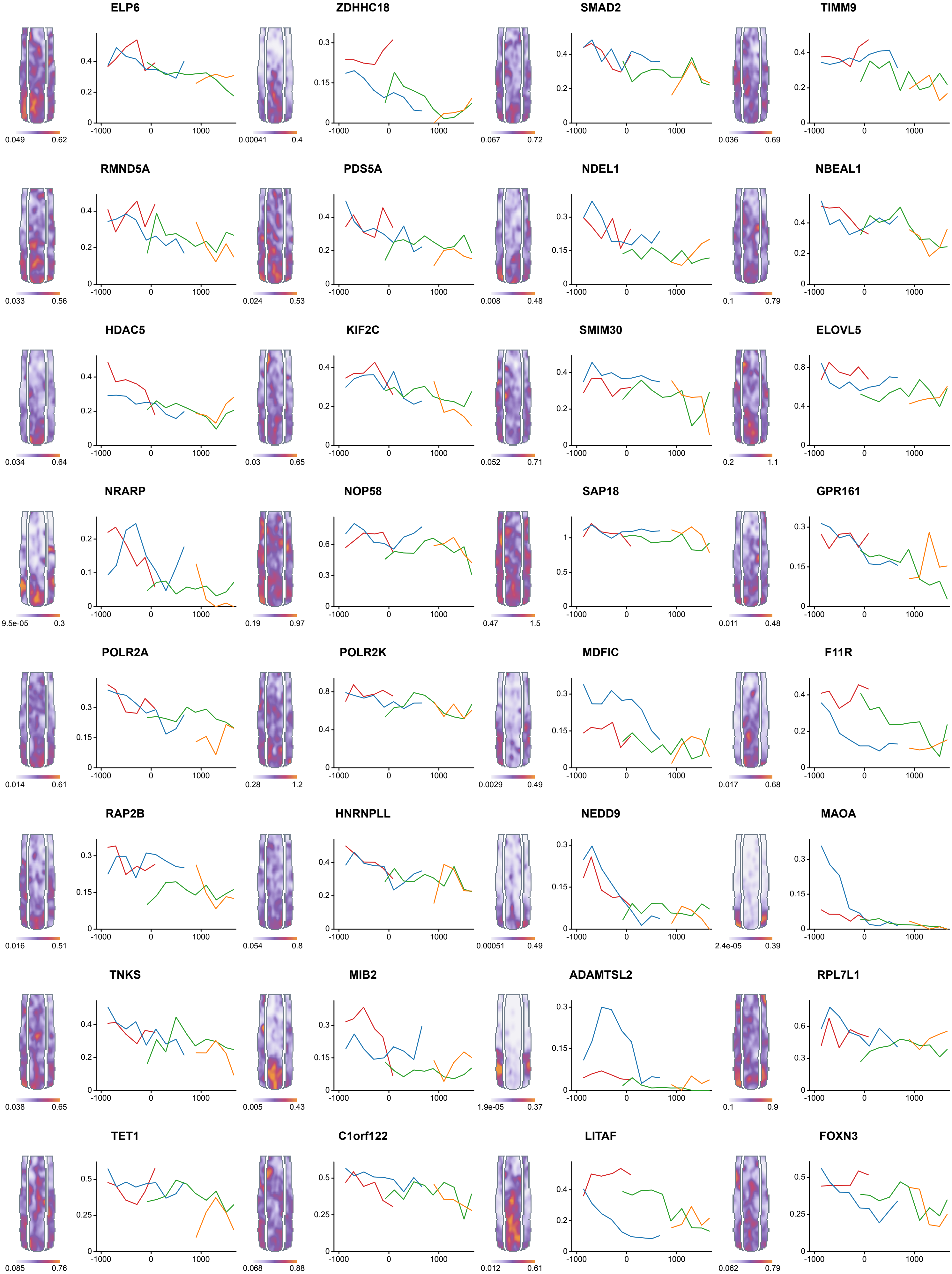

ELP6
0.4
0.2
0
-1000 0 1000
0.049 0.62
ZDHHC18
0.3
0.15
0
-1000 0 1000
0.00041 0.4
SMAD2
0.4
0.2
0
-1000 0 1000
0.067 0.72
TIMM9
0.4
0.2
0
-1000 0 1000
0.036 0.69
RMND5A
0.4
0.2
0
-1000 0 1000
0.033 0.56
PDS5A
0.4
0.2
0
-1000 0 1000
0.024 0.53
NDEL1
0.3
0.15
0
-1000 0 1000
0.008 0.48
NBEAL1
0.4
0.2
0
-1000 0 1000
0.1 0.79
HDAC5
0.4
0.2
0
-1000 0 1000
0.034 0.64
KIF2C
0.4
0.2
0
-1000 0 1000
0.03 0.65
SMIM30
0.4
0.2
0
-1000 0 1000
0.052 0.71
ELOVL5
0.8
0.4
0
-1000 0 1000
0.2 1.1
NRARP
0.2
0.1
0
-1000 0 1000
9.5e-05 0.3
NOP58
0.6
0.3
0
-1000 0 1000
0.19 0.97
SAP18
1
0.5
0
-1000 0 1000
0.47 1.5
GPR161
0.3
0.15
0
-1000 0 1000
0.011 0.48
POLR2A
0.3
0.15
0
-1000 0 1000
0.014 0.61
POLR2K
0.8
0.4
0
-1000 0 1000
0.28 1.2
MDFIC
0.3
0.15
0
-1000 0 1000
0.0029 0.49
F11R
0.4
0.2
0
-1000 0 1000
0.017 0.68
RAP2B
0.3
0.15
0
-1000 0 1000
0.016 0.51
HNRNPLL
0.4
0.2
0
-1000 0 1000
0.054 0.8
NEDD9
0.3
0.15
0
-1000 0 1000
0.00051 0.49
MAOA
0.3
0.15
0
-1000 0 1000
2.4e-05 0.39
TNKS
0.4
0.2
0
-1000 0 1000
0.038 0.65
MIB2
0.3
0.15
0
-1000 0 1000
0.005 0.43
ADAMTSL2
0.3
0.15
0
-1000 0 1000
1.9e-05 0.37
RPL7L1
0.6
0.3
0
-1000 0 1000
0.1 0.9
TET1
0.5
0.25
0
-1000 0 1000
0.085 0.76
C1orf122
0.5
0.25
0
-1000 0 1000
0.068 0.88
LITAF
0.4
0.2
0
-1000 0 1000
0.012 0.61
FOXN3
0.5
0.25
0
-1000 0 1000
0.062 0.79

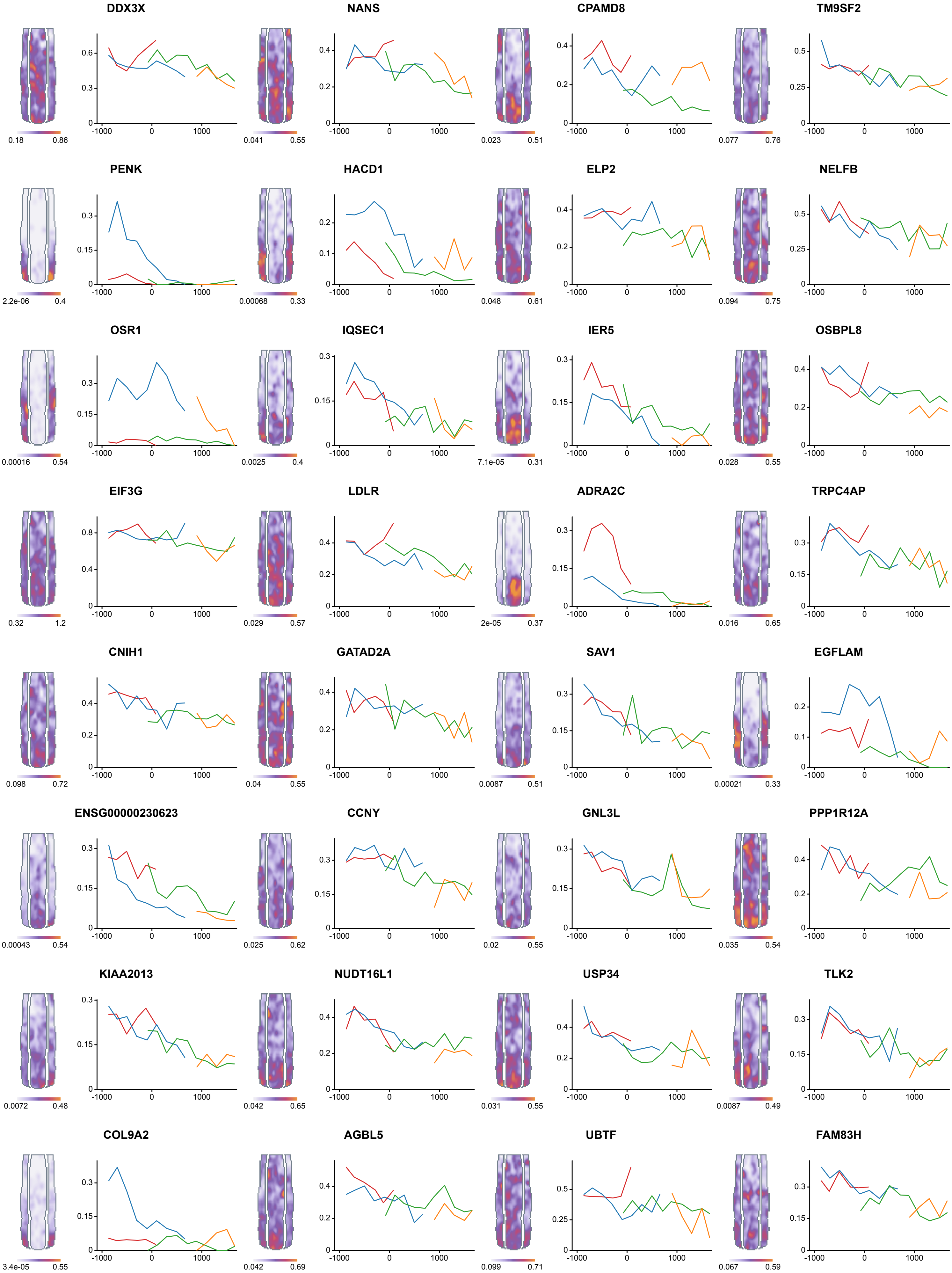

DDX3X
0.6
0.3
0
-1000 0 1000
0.18 0.86
NANS
0.4
0.2
0
-1000 0 1000
0.041 0.55
CPAMD8
0.4
0.2
0
-1000 0 1000
0.023 0.51
TM9SF2
0.5
0.25
0
-1000 0 1000
0.077 0.76
PENK
0.3
0.15
0
-1000 0 1000
2.2e-06 0.4
HACD1
0.2
0.1
0
-1000 0 1000
0.00068 0.33
ELP2
0.4
0.2
0
-1000 0 1000
0.048 0.61
NELFB
0.5
0.25
0
-1000 0 1000
0.094 0.75
OSR1
0.3
0.15
0
-1000 0 1000
0.00016 0.54
IQSEC1
0.3
0.15
0
-1000 0 1000
0.0025 0.4
IER5
0.3
0.15
0
-1000 0 1000
7.1e-05 0.31
OSBPL8
0.4
0.2
0
-1000 0 1000
0.028 0.55
EIF3G
0.8
0.4
0
-1000 0 1000
0.32 1.2
LDLR
0.4
0.2
0
-1000 0 1000
0.029 0.57
ADRA2C
0.3
0.15
0
-1000 0 1000
2e-05 0.37
TRPC4AP
0.3
0.15
0
-1000 0 1000
0.016 0.65
CNIH1
0.4
0.2
0
-1000 0 1000
0.098 0.72
GATAD2A
0.4
0.2
0
-1000 0 1000
0.04 0.55
SAV1
0.3
0.15
0
-1000 0 1000
0.0087 0.51
EGFLAM
0.2
0.1
0
-1000 0 1000
0.00021 0.33
ENSG00000230623
0.3
0.15
0
-1000 0 1000
0.00043 0.54
CCNY
0.3
0.15
0
-1000 0 1000
0.025 0.62
GNL3L
0.3
0.15
0
-1000 0 1000
0.02 0.55
PPP1R12A
0.4
0.2
0
-1000 0 1000
0.035 0.54
KIAA2013
0.3
0.15
0
-1000 0 1000
0.0072 0.48
NUDT16L1
0.4
0.2
0
-1000 0 1000
0.042 0.65
USP34
0.4
0.2
0
-1000 0 1000
0.031 0.55
TLK2
0.3
0.15
0
-1000 0 1000
0.0087 0.49
COL9A2
0.3
0.15
0
-1000 0 1000
3.4e-05 0.55
AGBL5
0.4
0.2
0
-1000 0 1000
0.042 0.69
UBTF
0.5
0.25
0
-1000 0 1000
0.099 0.71
FAM83H
0.3
0.15
0
-1000 0 1000
0.067 0.59

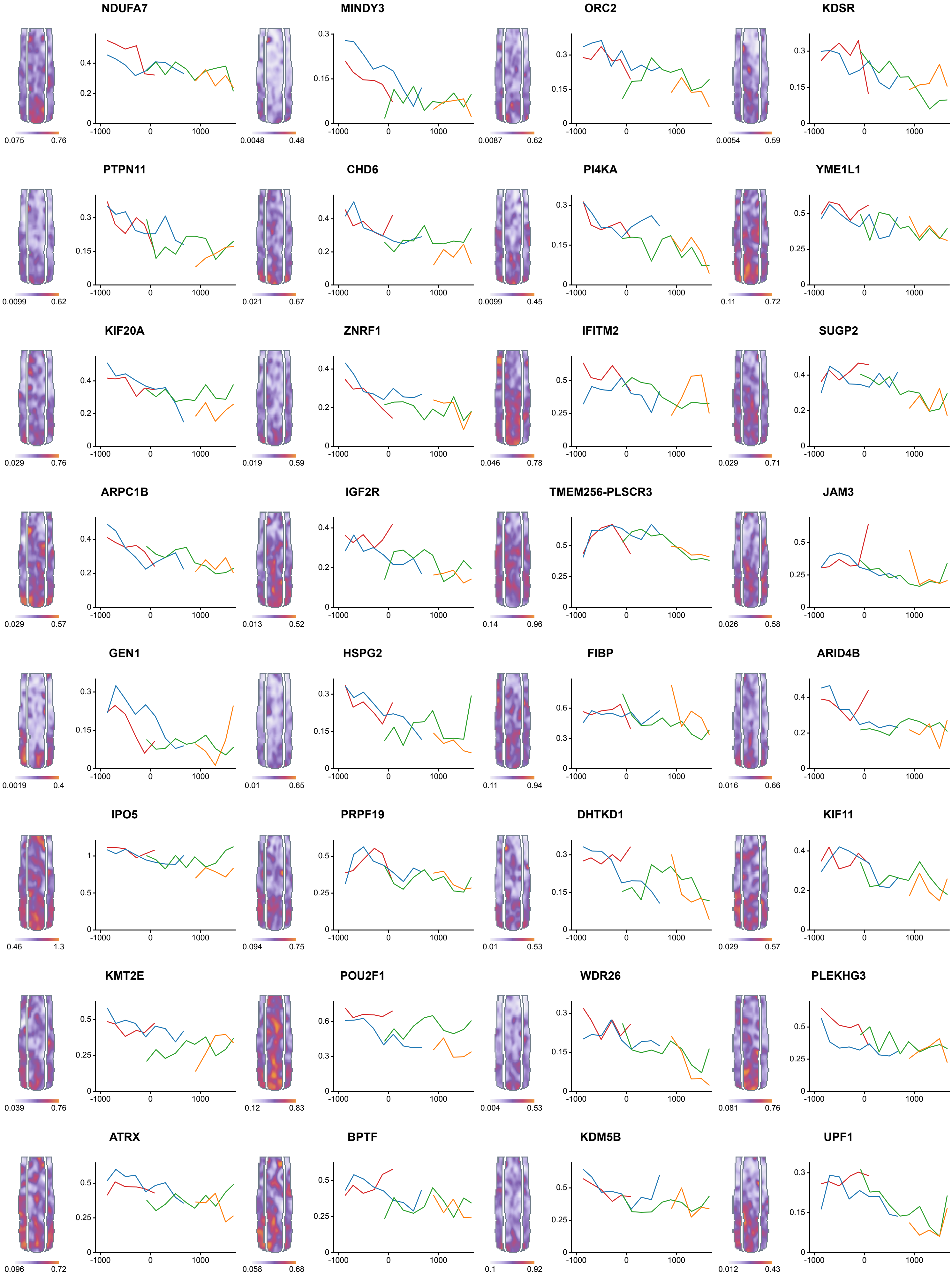

NDUFA7
0.4 0.2 0
-1000 0 1000
0.075 0.76
MINDY3
0.3 0.15 0
-1000 0 1000
0.0048 0.48
ORC2
0.3 0.15 0
-1000 0 1000
0.0087 0.62
KDSR
0.3 0.15 0
-1000 0 1000
0.0054 0.59
PTPN11
0.3 0.15 0
-1000 0 1000
0.0099 0.62
CHD6
0.4 0.2 0
-1000 0 1000
0.021 0.67
PI4KA
0.3 0.15 0
-1000 0 1000
0.0099 0.45
YME1L1
0.5 0.25 0
-1000 0 1000
0.11 0.72
KIF20A
0.4 0.2 0
-1000 0 1000
0.029 0.76
ZNRF1
0.4 0.2 0
-1000 0 1000
0.019 0.59
IFITM2
0.5 0.25 0
-1000 0 1000
0.046 0.78
SUGP2
0.4 0.2 0
-1000 0 1000
0.029 0.71
ARPC1B
0.4 0.2 0
-1000 0 1000
0.029 0.57
IGF2R
0.4 0.2 0
-1000 0 1000
0.013 0.52
TMEM256-PLSCR3
0.5 0.25 0
-1000 0 1000
0.14 0.96
JAM3
0.5 0.25 0
-1000 0 1000
0.026 0.58
GEN1
0.3 0.15 0
-1000 0 1000
0.0019 0.4
HSPG2
0.3 0.15 0
-1000 0 1000
0.01 0.65
FIBP
0.6 0.3 0
-1000 0 1000
0.11 0.94
ARID4B
0.4 0.2 0
-1000 0 1000
0.016 0.66
IPO5
1 0.5 0
-1000 0 1000
0.46 1.3
PRPF19
0.5 0.25 0
-1000 0 1000
0.094 0.75
DHTKD1
0.3 0.15 0
-1000 0 1000
0.01 0.53
KIF11
0.4 0.2 0
-1000 0 1000
0.029 0.57
KMT2E
0.5 0.25 0
-1000 0 1000
0.039 0.76
POU2F1
0.6 0.3 0
-1000 0 1000
0.12 0.83
WDR26
0.3 0.15 0
-1000 0 1000
0.004 0.53
PLEKHG3
0.5 0.25 0
-1000 0 1000
0.081 0.76
ATRX
0.5 0.25 0
-1000 0 1000
0.096 0.72
BPTF
0.5 0.25 0
-1000 0 1000
0.058 0.68
KDM5B
0.5 0.25 0
-1000 0 1000
0.1 0.92
UPF1
0.3 0.15 0
-1000 0 1000
0.012 0.43

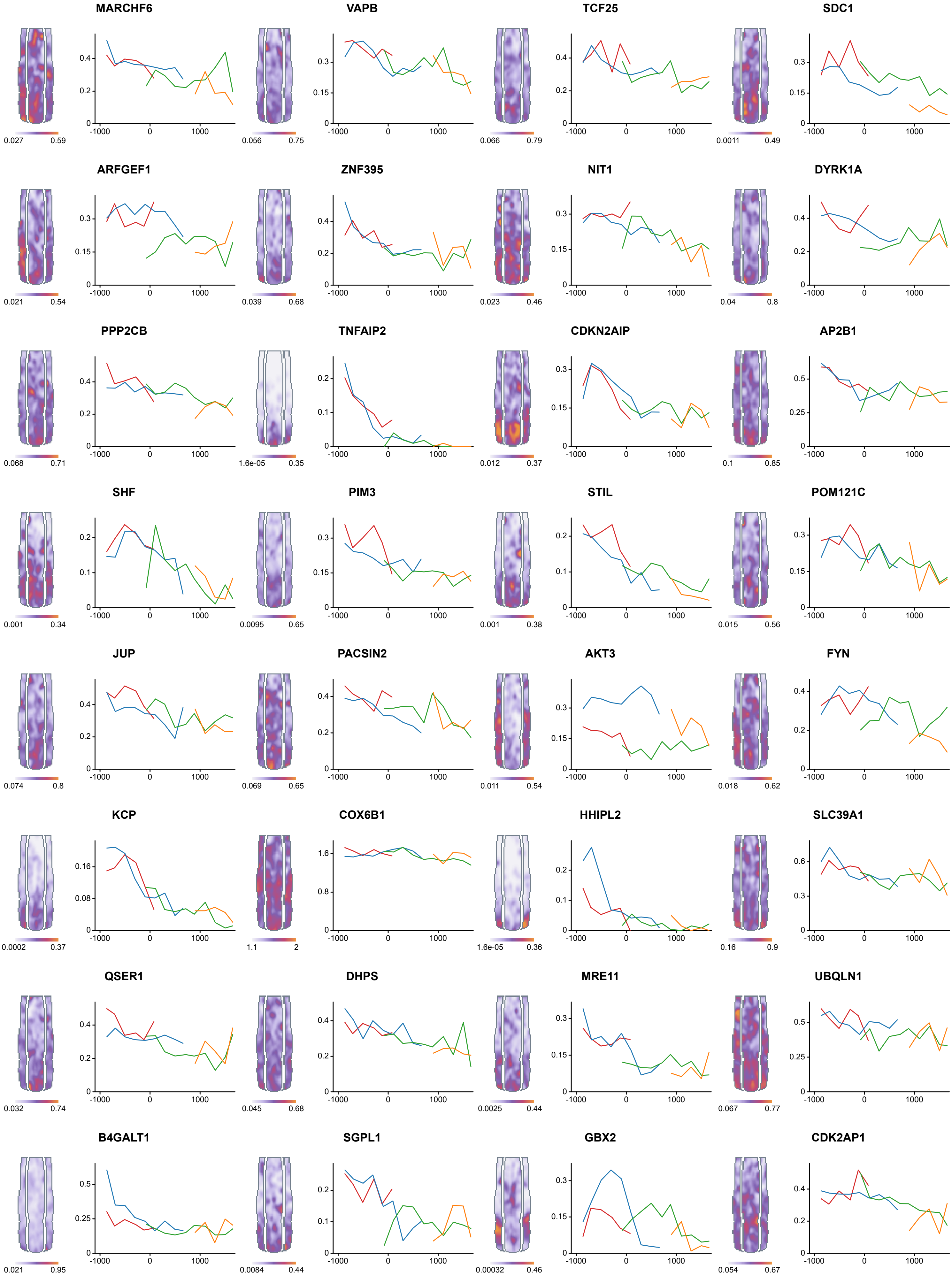

MARCHF6
0.4
0.2
0
-1000 0 1000
0.027 0.59

VAPB
0.3
0.15
0
-1000 0 1000
0.056 0.75

TCF25
0.4
0.2
0
-1000 0 1000
0.066 0.79

SDC1
0.3
0.15
0
-1000 0 1000
0.0011 0.49

ARFGEF1
0.3
0.15
0
-1000 0 1000
0.021 0.54

ZNF395
0.4
0.2
0
-1000 0 1000
0.039 0.68

NIT1
0.3
0.15
0
-1000 0 1000
0.023 0.46

DYRK1A
0.4
0.2
0
-1000 0 1000
0.04 0.8

PPP2CB
0.4
0.2
0
-1000 0 1000
0.068 0.71

TNFAIP2
0.2
0.1
0
-1000 0 1000
1.6e-05 0.35

CDKN2AIP
0.3
0.15
0
-1000 0 1000
0.012 0.37

AP2B1
0.5
0.25
0
-1000 0 1000
0.1 0.85

SHF
0.2
0.1
0
-1000 0 1000
0.001 0.34

PIM3
0.3
0.15
0
-1000 0 1000
0.0095 0.65

STIL
0.2
0.1
0
-1000 0 1000
0.001 0.38

POM121C
0.3
0.15
0
-1000 0 1000
0.015 0.56

JUP
0.4
0.2
0
-1000 0 1000
0.074 0.8

PACSIN2
0.4
0.2
0
-1000 0 1000
0.069 0.65

AKT3
0.3
0.15
0
-1000 0 1000
0.011 0.54

FYN
0.4
0.2
0
-1000 0 1000
0.018 0.62

KCP
0.16
0.08
0
-1000 0 1000
0.0002 0.37

COX6B1
1.6
0.8
0
-1000 0 1000
1.1 2

HHIPL2
0.2
0.1
0
-1000 0 1000
1.6e-05 0.36

SLC39A1
0.6
0.3
0
-1000 0 1000
0.16 0.9

QSER1
0.4
0.2
0
-1000 0 1000
0.032 0.74

DHPS
0.4
0.2
0
-1000 0 1000
0.045 0.68

MRE11
0.3
0.15
0
-1000 0 1000
0.0025 0.44

UBQLN1
0.5
0.25
0
-1000 0 1000
0.067 0.77

B4GALT1
0.5
0.25
0
-1000 0 1000
0.021 0.95

SGPL1
0.2
0.1
0
-1000 0 1000
0.0084 0.44

GBX2
0.3
0.15
0
-1000 0 1000
0.00032 0.46

CDK2AP1
0.4
0.2
0
-1000 0 1000
0.054 0.67

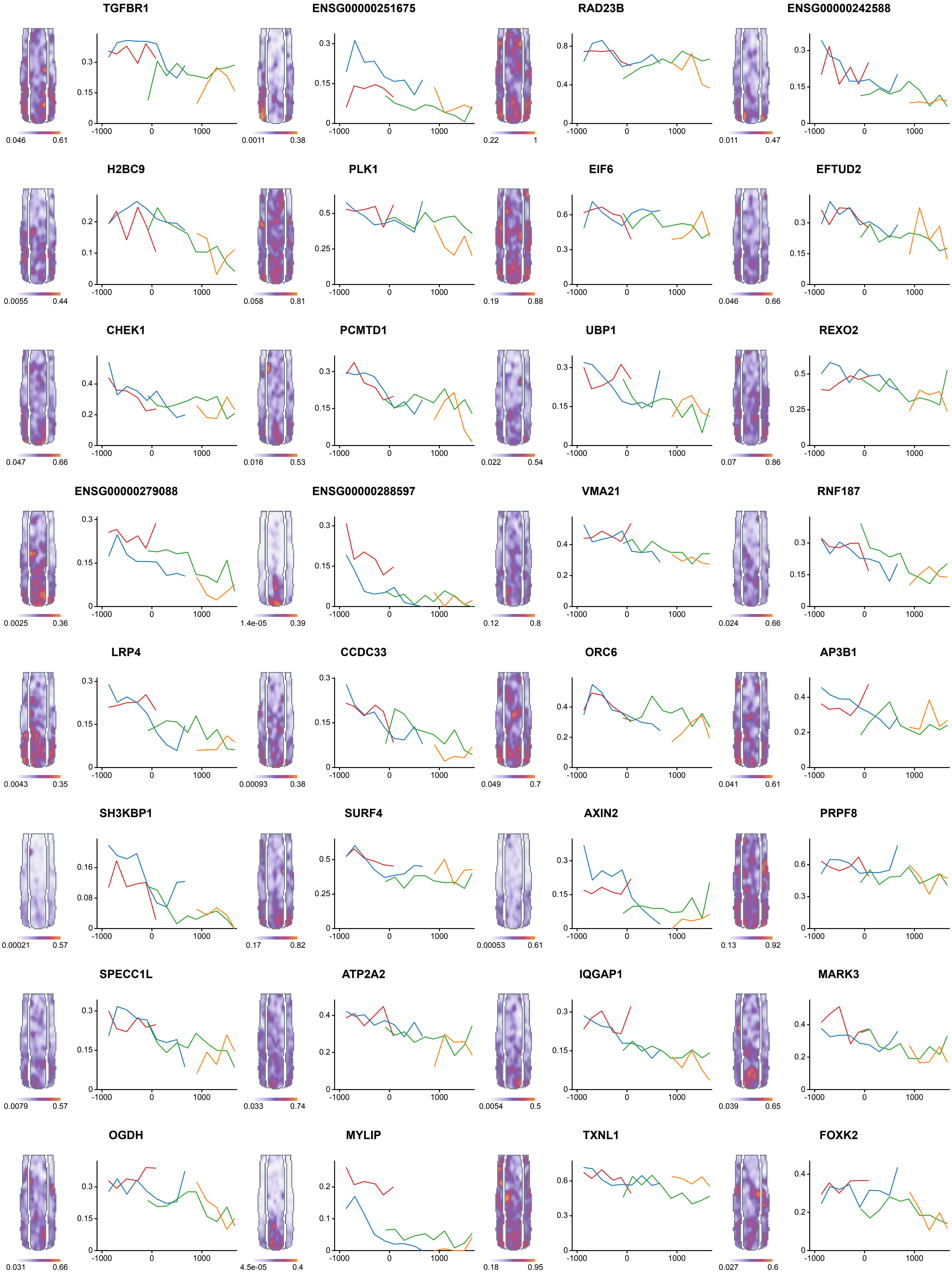

TGFBR1
0.3
0.15
0
-1000 0 1000
0.046 0.61

ENSG00000251675
0.3
0.15
0
-1000 0 1000
0.0011 0.38

RAD23B
0.8
0.4
0
-1000 0 1000
0.22 1

ENSG00000242588
0.3
0.15
0
-1000 0 1000
0.011 0.47

H2BC9
0.2
0.1
0
-1000 0 1000
0.0055 0.44

PLK1
0.5
0.25
0
-1000 0 1000
0.058 0.81

EIF6
0.6
0.3
0
-1000 0 1000
0.19 0.88

EFTUD2
0.3
0.15
0
-1000 0 1000
0.046 0.66

CHEK1
0.4
0.2
0
-1000 0 1000
0.047 0.66

PCMTD1
0.3
0.15
0
-1000 0 1000
0.016 0.53

UBP1
0.3
0.15
0
-1000 0 1000
0.022 0.54

REXO2
0.5
0.25
0
-1000 0 1000
0.07 0.86

ENSG00000279088
0.3
0.15
0
-1000 0 1000
0.0025 0.36

ENSG00000288597
0.3
0.15
0
-1000 0 1000
1.4e-05 0.39

VMA21
0.4
0.2
0
-1000 0 1000
0.12 0.8

RNF187
0.3
0.15
0
-1000 0 1000
0.024 0.66

LRP4
0.3
0.15
0
-1000 0 1000
0.0043 0.35

CCDC33
0.3
0.15
0
-1000 0 1000
0.00093 0.38

ORC6
0.4
0.2
0
-1000 0 1000
0.049 0.7

AP3B1
0.4
0.2
0
-1000 0 1000
0.041 0.61

SH3KBP1
0.16
0.08
0
-1000 0 1000
0.00021 0.57

SURF4
0.5
0.25
0
-1000 0 1000
0.17 0.82

AXIN2
0.3
0.15
0
-1000 0 1000
0.00053 0.61

PRPF8
0.6
0.3
0
-1000 0 1000
0.13 0.92

SPECC1L
0.3
0.15
0
-1000 0 1000
0.0079 0.57

ATP2A2
0.4
0.2
0
-1000 0 1000
0.033 0.74

IQGAP1
0.3
0.15
0
-1000 0 1000
0.0054 0.5

MARK3
0.4
0.2
0
-1000 0 1000
0.039 0.65

OGDH
0.3
0.15
0
-1000 0 1000
0.031 0.66

MYLIP
0.2
0.1
0
-1000 0 1000
4.5e-05 0.4

TXNL1
0.6
0.3
0
-1000 0 1000
0.18 0.95

FOXK2
0.4
0.2
0
-1000 0 1000
0.027 0.6

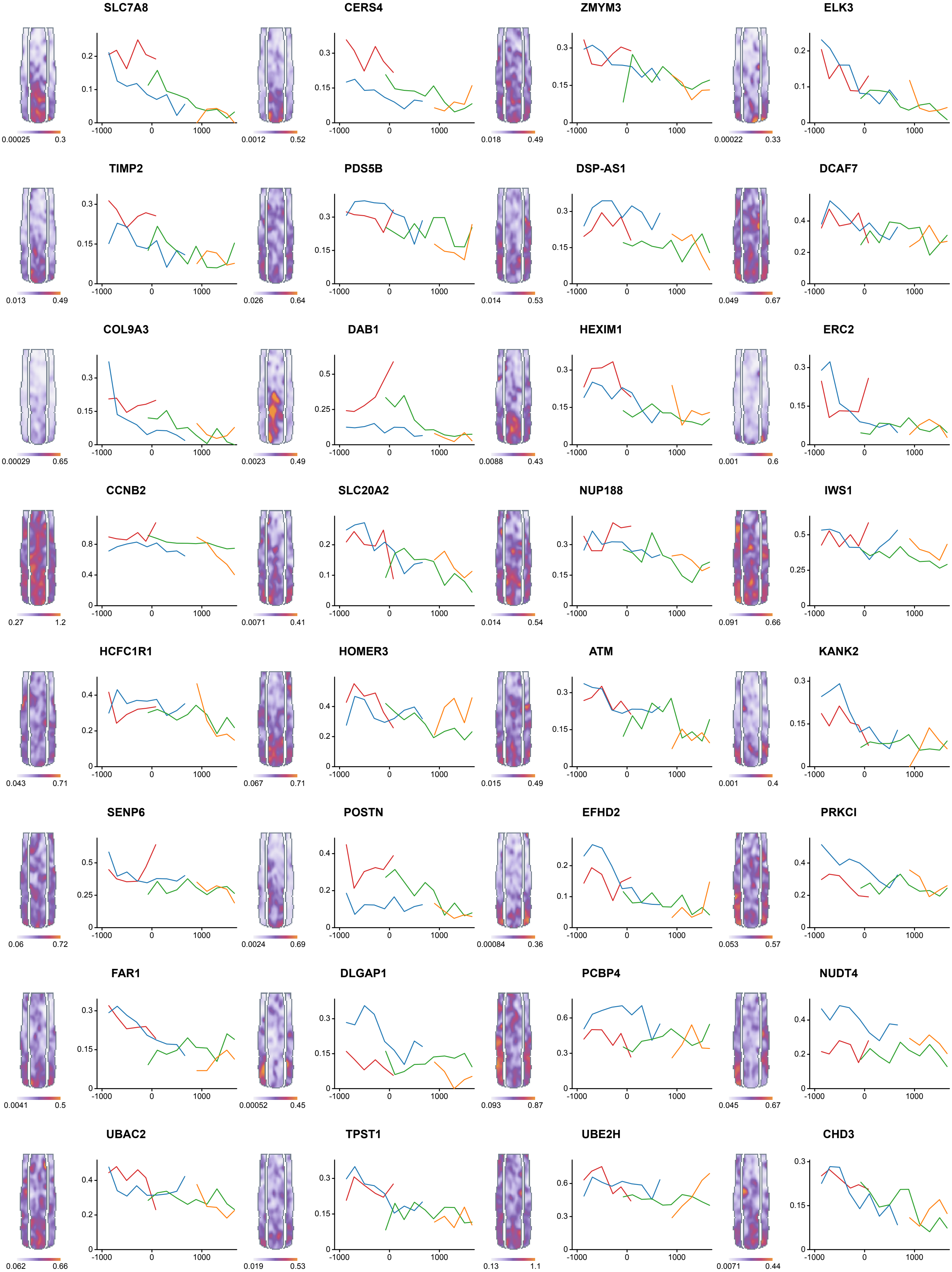

SLC7A8
0.2 0.1 0
-1000 0 1000
0.00025 0.3
CERS4
0.3 0.15 0
-1000 0 1000
0.0012 0.52
ZMYM3
0.3 0.15 0
-1000 0 1000
0.018 0.49
ELK3
0.2 0.1 0
-1000 0 1000
0.00022 0.33
TIMP2
0.3 0.15 0
-1000 0 1000
0.013 0.49
PDS5B
0.3 0.15 0
-1000 0 1000
0.026 0.64
DSP-AS1
0.3 0.15 0
-1000 0 1000
0.014 0.53
DCAF7
0.4 0.2 0
-1000 0 1000
0.049 0.67
COL9A3
0.3 0.15 0
-1000 0 1000
0.00029 0.65
DAB1
0.5 0.25 0
-1000 0 1000
0.0023 0.49
HEXIM1
0.3 0.15 0
-1000 0 1000
0.0088 0.43
ERC2
0.3 0.15 0
-1000 0 1000
0.001 0.6
CCNB2
0.8 0.4 0
-1000 0 1000
0.27 1.2
SLC20A2
0.2 0.1 0
-1000 0 1000
0.0071 0.41
NUP188
0.3 0.15 0
-1000 0 1000
0.014 0.54
IWS1
0.5 0.25 0
-1000 0 1000
0.091 0.66
HCFC1R1
0.4 0.2 0
-1000 0 1000
0.043 0.71
HOMER3
0.4 0.2 0
-1000 0 1000
0.067 0.71
ATM
0.3 0.15 0
-1000 0 1000
0.015 0.49
KANK2
0.3 0.15 0
-1000 0 1000
0.001 0.4
SENP6
0.5 0.25 0
-1000 0 1000
0.06 0.72
POSTN
0.4 0.2 0
-1000 0 1000
0.0024 0.69
EFHD2
0.2 0.1 0
-1000 0 1000
0.00084 0.36
PRKCI
0.4 0.2 0
-1000 0 1000
0.053 0.57
FAR1
0.3 0.15 0
-1000 0 1000
0.0041 0.5
DLGAP1
0.3 0.15 0
-1000 0 1000
0.00052 0.45
PCBP4
0.6 0.3 0
-1000 0 1000
0.093 0.87
NUDT4
0.4 0.2 0
-1000 0 1000
0.045 0.67
UBAC2
0.4 0.2 0
-1000 0 1000
0.062 0.66
TPST1
0.3 0.15 0
-1000 0 1000
0.019 0.53
UBE2H
0.6 0.3 0
-1000 0 1000
0.13 1.1
CHD3
0.3 0.15 0
-1000 0 1000
0.0071 0.44

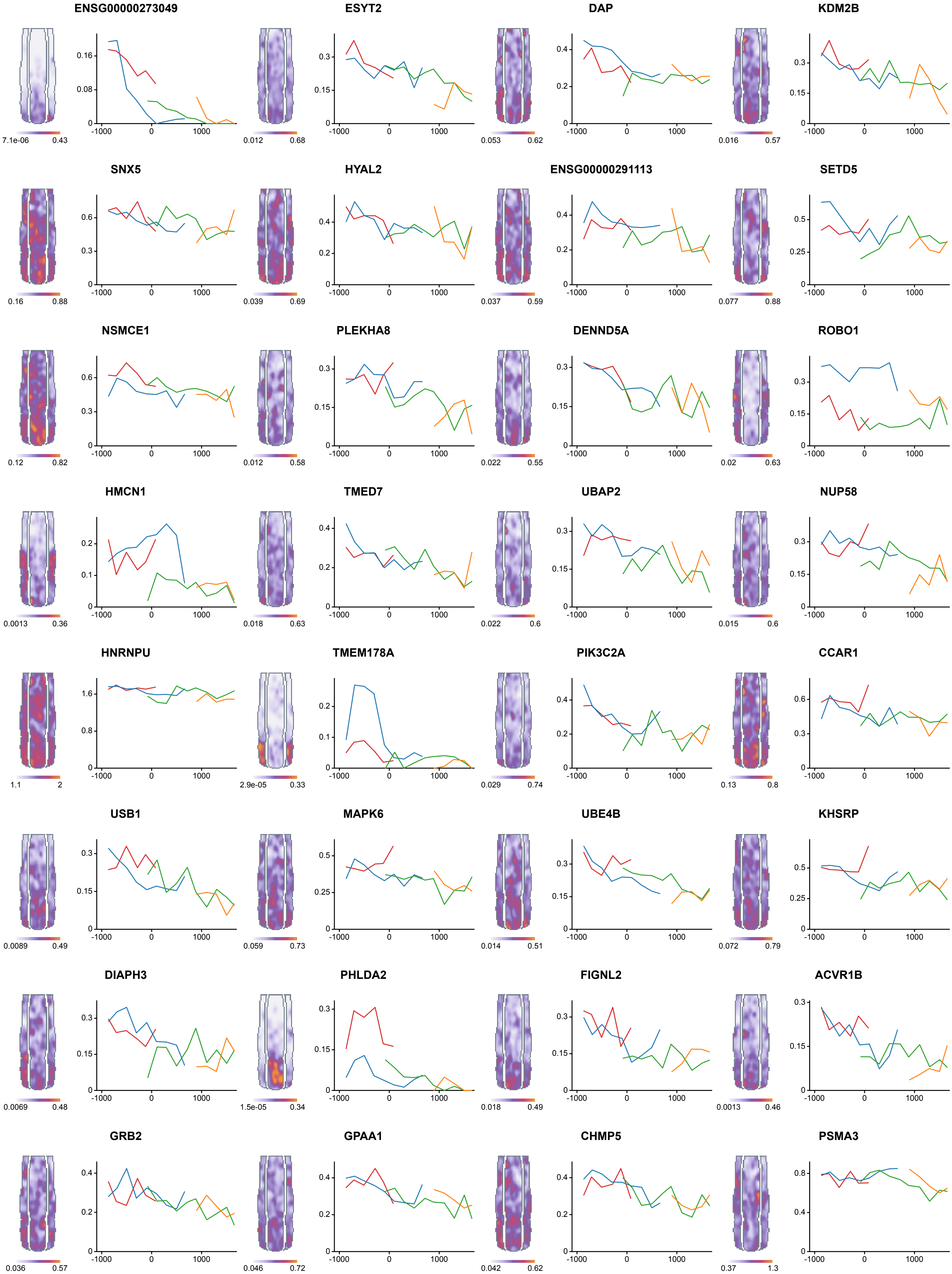

ENSG00000273049
0.16
0.08
0
-1000 0 1000
7.1e-06 0.43
ESYT2
0.3
0.15
0
-1000 0 1000
0.012 0.68
DAP
0.4
0.2
0
-1000 0 1000
0.053 0.62
KDM2B
0.3
0.15
0
-1000 0 1000
0.016 0.57
SNX5
0.6
0.3
0
-1000 0 1000
0.16 0.88
HYAL2
0.4
0.2
0
-1000 0 1000
0.039 0.69
ENSG00000291113
0.4
0.2
0
-1000 0 1000
0.037 0.59
SETD5
0.5
0.25
0
-1000 0 1000
0.077 0.88
NSMCE1
0.6
0.3
0
-1000 0 1000
0.12 0.82
PLEKHA8
0.3
0.15
0
-1000 0 1000
0.012 0.58
DENND5A
0.3
0.15
0
-1000 0 1000
0.022 0.55
ROBO1
0.3
0.15
0
-1000 0 1000
0.02 0.63
HMCN1
0.2
0.1
0
-1000 0 1000
0.0013 0.36
TMED7
0.4
0.2
0
-1000 0 1000
0.018 0.63
UBAP2
0.3
0.15
0
-1000 0 1000
0.022 0.6
NUP58
0.3
0.15
0
-1000 0 1000
0.015 0.6
HNRNPU
1.6
0.8
0
-1000 0 1000
1.1 2
TMEM178A
0.2
0.1
0
-1000 0 1000
2.9e-05 0.33
PIK3C2A
0.4
0.2
0
-1000 0 1000
0.029 0.74
CCAR1
0.6
0.3
0
-1000 0 1000
0.13 0.8
USB1
0.3
0.15
0
-1000 0 1000
0.0089 0.49
MAPK6
0.5
0.25
0
-1000 0 1000
0.059 0.73
UBE4B
0.3
0.15
0
-1000 0 1000
0.014 0.51
KHSRP
0.5
0.25
0
-1000 0 1000
0.072 0.79
DIAPH3
0.3
0.15
0
-1000 0 1000
0.0069 0.48
PHLDA2
0.3
0.15
0
-1000 0 1000
1.5e-05 0.34
FIGNL2
0.3
0.15
0
-1000 0 1000
0.018 0.49
ACVR1B
0.3
0.15
0
-1000 0 1000
0.0013 0.46
GRB2
0.4
0.2
0
-1000 0 1000
0.036 0.57
GPAA1
0.4
0.2
0
-1000 0 1000
0.046 0.72
CHMP5
0.4
0.2
0
-1000 0 1000
0.042 0.62
PSMA3
0.8
0.4
0
-1000 0 1000
0.37 1.3

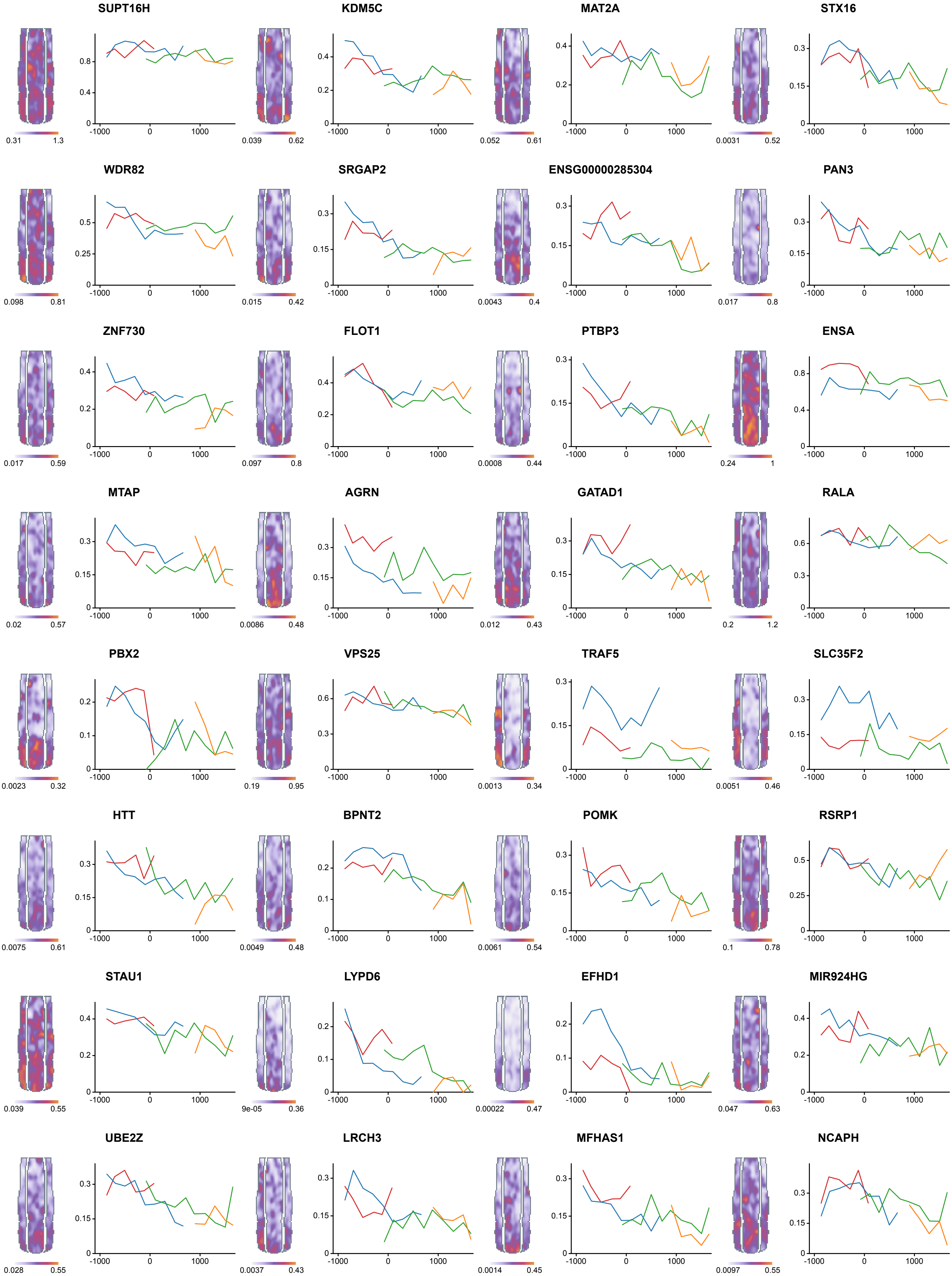

SUPT16H
0.8
0.4
0
-1000 0 1000
0.31 1.3

KDM5C
0.4
0.2
0
-1000 0 1000
0.039 0.62

MAT2A
0.4
0.2
0
-1000 0 1000
0.052 0.61

STX16
0.3
0.15
0
-1000 0 1000
0.0031 0.52

WDR82
0.5
0.25
0
-1000 0 1000
0.098 0.81

SRGAP2
0.3
0.15
0
-1000 0 1000
0.015 0.42

ENSG00000285304
0.3
0.15
0
-1000 0 1000
0.0043 0.4

PAN3
0.3
0.15
0
-1000 0 1000
0.017 0.8

ZNF730
0.4
0.2
0
-1000 0 1000
0.017 0.59

FLOT1
0.4
0.2
0
-1000 0 1000
0.097 0.8

PTBP3
0.3
0.15
0
-1000 0 1000
0.0008 0.44

ENSA
0.8
0.4
0
-1000 0 1000
0.24 1

MTAP
0.3
0.15
0
-1000 0 1000
0.02 0.57

AGRN
0.3
0.15
0
-1000 0 1000
0.0086 0.48

GATAD1
0.3
0.15
0
-1000 0 1000
0.012 0.43

RALA
0.6
0.3
0
-1000 0 1000
0.2 1.2

PBX2
0.2
0.1
0
-1000 0 1000
0.0023 0.32

VPS25
0.6
0.3
0
-1000 0 1000
0.19 0.95

TRAF5
0.3
0.15
0
-1000 0 1000
0.0013 0.34

SLC35F2
0.3
0.15
0
-1000 0 1000
0.0051 0.46

HTT
0.3
0.15
0
-1000 0 1000
0.0075 0.61

BPNT2
0.2
0.1
0
-1000 0 1000
0.0049 0.48

POMK
0.3
0.15
0
-1000 0 1000
0.0061 0.54

RSRP1
0.5
0.25
0
-1000 0 1000
0.1 0.78

STAU1
0.4
0.2
0
-1000 0 1000
0.039 0.55

LYPD6
0.2
0.1
0
-1000 0 1000
9e-05 0.36

EFHD1
0.2
0.1
0
-1000 0 1000
0.00022 0.47

MIR924HG
0.4
0.2
0
-1000 0 1000
0.047 0.63

UBE2Z
0.3
0.15
0
-1000 0 1000
0.028 0.55

LRCH3
0.3
0.15
0
-1000 0 1000
0.0037 0.43

MFHAS1
0.3
0.15
0
-1000 0 1000
0.0014 0.45

NCAPH
0.3
0.15
0
-1000 0 1000
0.0097 0.55

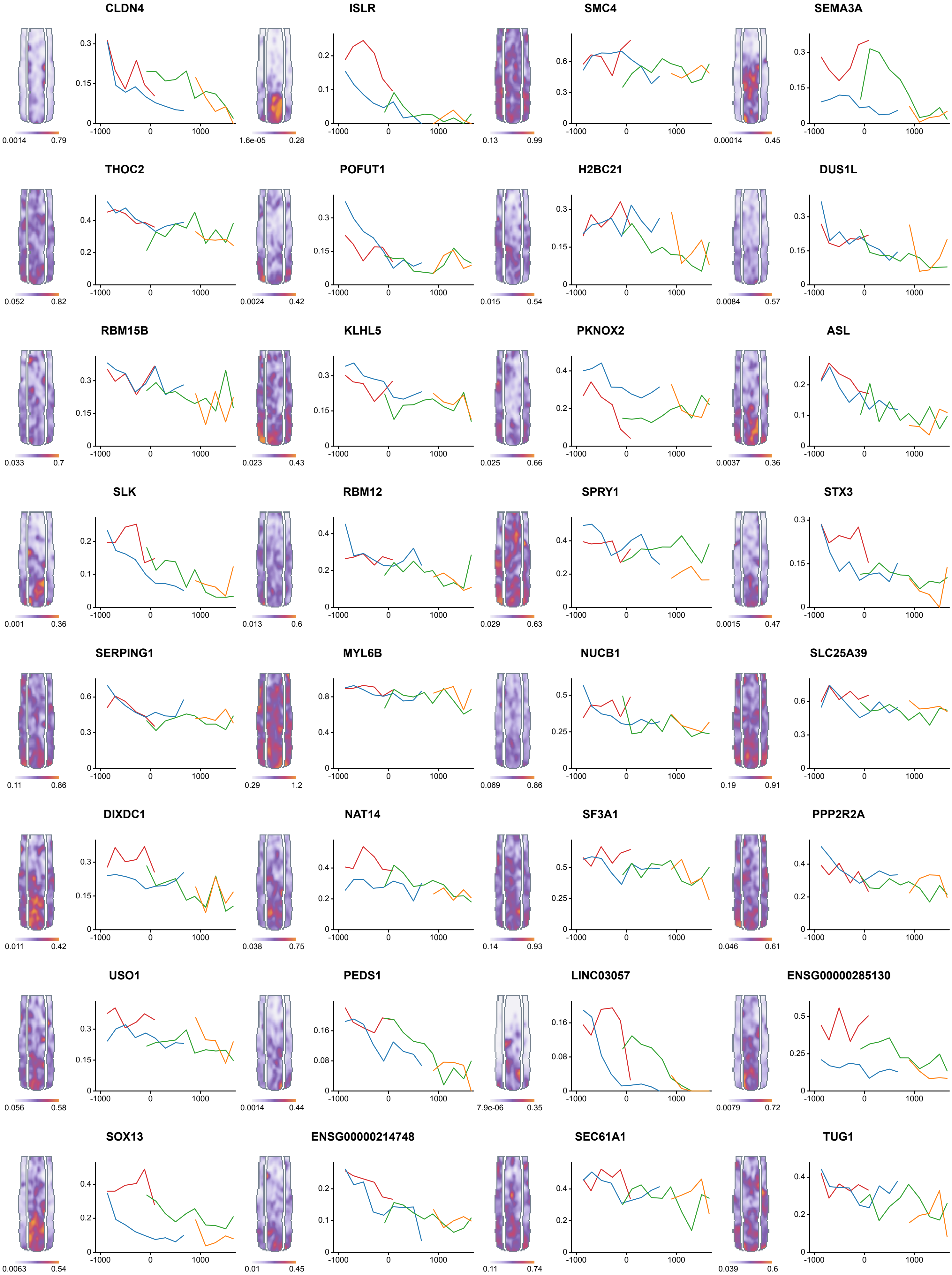

CLDN4
0.3 0.15 0
-1000 0 1000
0.0014 0.79
ISLR
0.2 0.1 0
-1000 0 1000
1.6e-05 0.28
SMC4
0.6 0.3 0
-1000 0 1000
0.13 0.99
SEMA3A
0.3 0.15 0
-1000 0 1000
0.00014 0.45
THOC2
0.4 0.2 0
-1000 0 1000
0.052 0.82
POFUT1
0.3 0.15 0
-1000 0 1000
0.0024 0.42
H2BC21
0.3 0.15 0
-1000 0 1000
0.015 0.54
DUS1L
0.3 0.15 0
-1000 0 1000
0.0084 0.57
RBM15B
0.3 0.15 0
-1000 0 1000
0.033 0.7
KLHL5
0.3 0.15 0
-1000 0 1000
0.023 0.43
PKNOX2
0.4 0.2 0
-1000 0 1000
0.025 0.66
ASL
0.2 0.1 0
-1000 0 1000
0.0037 0.36
SLK
0.2 0.1 0
-1000 0 1000
0.001 0.36
RBM12
0.4 0.2 0
-1000 0 1000
0.013 0.6
SPRY1
0.4 0.2 0
-1000 0 1000
0.029 0.63
STX3
0.3 0.15 0
-1000 0 1000
0.0015 0.47
SERPING1
0.6 0.3 0
-1000 0 1000
0.11 0.86
MYL6B
0.8 0.4 0
-1000 0 1000
0.29 1.2
NUCB1
0.5 0.25 0
-1000 0 1000
0.069 0.86
SLC25A39
0.6 0.3 0
-1000 0 1000
0.19 0.91
DIXDC1
0.3 0.15 0
-1000 0 1000
0.011 0.42
NAT14
0.4 0.2 0
-1000 0 1000
0.038 0.75
SF3A1
0.5 0.25 0
-1000 0 1000
0.14 0.93
PPP2R2A
0.4 0.2 0
-1000 0 1000
0.046 0.61
USO1
0.3 0.15 0
-1000 0 1000
0.056 0.58
PEDS1
0.16 0.08 0
-1000 0 1000
0.0014 0.44
LINC03057
0.16 0.08 0
-1000 0 1000
7.9e-06 0.35
ENSG00000285130
0.5 0.25 0
-1000 0 1000
0.0079 0.72
SOX13
0.4 0.2 0
-1000 0 1000
0.0063 0.54
ENSG00000214748
0.2 0.1 0
-1000 0 1000
0.01 0.45
SEC61A1
0.4 0.2 0
-1000 0 1000
0.11 0.74
TUG1
0.4 0.2 0
-1000 0 1000
0.039 0.6

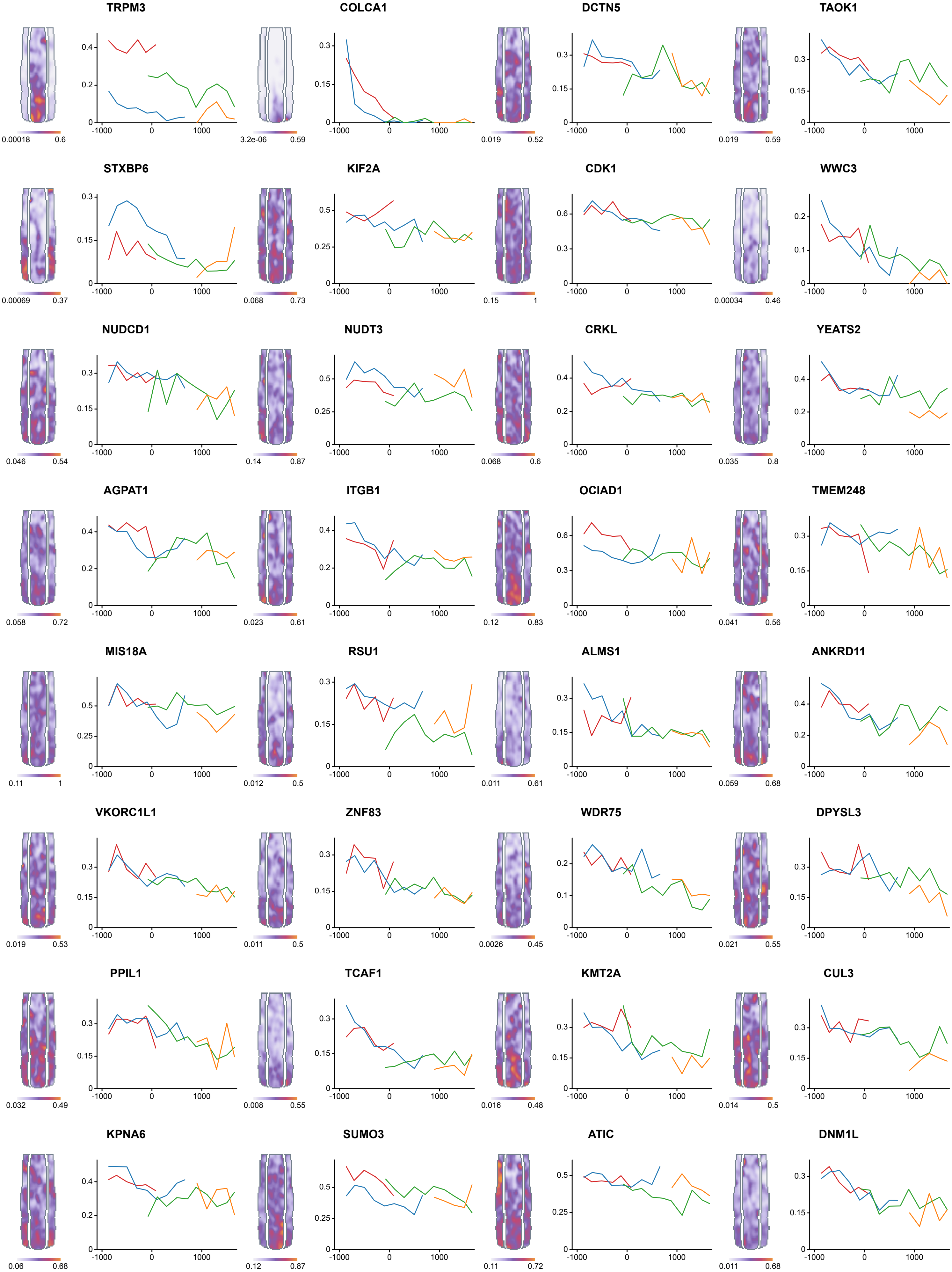

TRPM3
0.4 0.2 0
-1000 0 1000
0.00018 0.6
COLCA1
0.3 0.15 0
-1000 0 1000
3.2e-06 0.59
DCTN5
0.3 0.15 0
-1000 0 1000
0.019 0.52
TAOK1
0.3 0.15 0
-1000 0 1000
0.019 0.59
STXBP6
0.3 0.15 0
-1000 0 1000
0.00069 0.37
KIF2A
0.5 0.25 0
-1000 0 1000
0.068 0.73
CDK1
0.6 0.3 0
-1000 0 1000
0.15 1
WWC3
0.2 0.1 0
-1000 0 1000
0.00034 0.46
NUDCD1
0.3 0.15 0
-1000 0 1000
0.046 0.54
NUDT3
0.5 0.25 0
-1000 0 1000
0.14 0.87
CRKL
0.4 0.2 0
-1000 0 1000
0.068 0.6
YEATS2
0.4 0.2 0
-1000 0 1000
0.035 0.8
AGPAT1
0.4 0.2 0
-1000 0 1000
0.058 0.72
ITGB1
0.4 0.2 0
-1000 0 1000
0.023 0.61
OCIAD1
0.6 0.3 0
-1000 0 1000
0.12 0.83
TMEM248
0.3 0.15 0
-1000 0 1000
0.041 0.56
MIS18A
0.5 0.25 0
-1000 0 1000
0.11 1
RSU1
0.3 0.15 0
-1000 0 1000
0.012 0.5
ALMS1
0.3 0.15 0
-1000 0 1000
0.011 0.61
ANKRD11
0.4 0.2 0
-1000 0 1000
0.059 0.68
VKORC1L1
0.3 0.15 0
-1000 0 1000
0.019 0.53
ZNF83
0.3 0.15 0
-1000 0 1000
0.011 0.5
WDR75
0.2 0.1 0
-1000 0 1000
0.0026 0.45
DPYSL3
0.3 0.15 0
-1000 0 1000
0.021 0.55
PPIL1
0.3 0.15 0
-1000 0 1000
0.032 0.49
TCAF1
0.3 0.15 0
-1000 0 1000
0.008 0.55
KMT2A
0.3 0.15 0
-1000 0 1000
0.016 0.48
CUL3
0.3 0.15 0
-1000 0 1000
0.014 0.5
KPNA6
0.4 0.2 0
-1000 0 1000
0.06 0.68
SUMO3
0.5 0.25 0
-1000 0 1000
0.12 0.87
ATIC
0.5 0.25 0
-1000 0 1000
0.11 0.72
DNM1L
0.3 0.15 0
-1000 0 1000
0.011 0.68

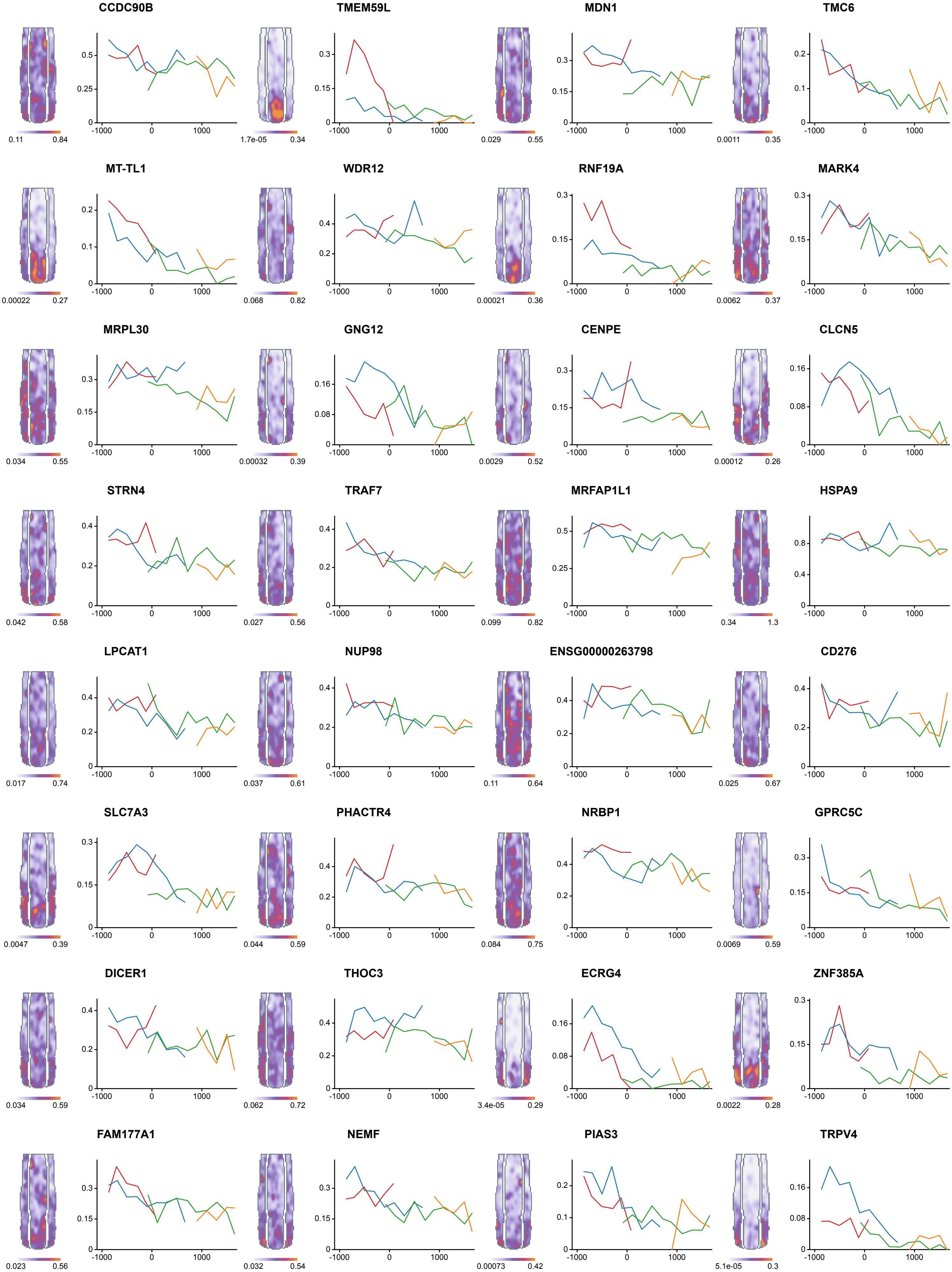

CCDC90B
0.5 0.25 0
-1000 0 1000
0.11 0.84
TMEM59L
0.3 0.15 0
-1000 0 1000
1.7e-05 0.34
MDN1
0.3 0.15 0
-1000 0 1000
0.029 0.55
TMC6
0.2 0.1 0
-1000 0 1000
0.0011 0.35
MT-TL1
0.2 0.1 0
-1000 0 1000
0.00022 0.27
WDR12
0.4 0.2 0
-1000 0 1000
0.068 0.82
RNF19A
0.3 0.15 0
-1000 0 1000
0.00021 0.36
MARK4
0.3 0.15 0
-1000 0 1000
0.0062 0.37
MRPL30
0.3 0.15 0
-1000 0 1000
0.034 0.55
GNG12
0.16 0.08 0
-1000 0 1000
0.00032 0.39
CENPE
0.3 0.15 0
-1000 0 1000
0.0029 0.52
CLCN5
0.16 0.08 0
-1000 0 1000
0.00012 0.26
STRN4
0.4 0.2 0
-1000 0 1000
0.042 0.58
TRAF7
0.4 0.2 0
-1000 0 1000
0.027 0.56
MRFAP1L1
0.5 0.25 0
-1000 0 1000
0.099 0.82
HSPA9
0.8 0.4 0
-1000 0 1000
0.34 1.3
LPCAT1
0.4 0.2 0
-1000 0 1000
0.017 0.74
NUP98
0.4 0.2 0
-1000 0 1000
0.037 0.61
ENSG00000263798
0.4 0.2 0
-1000 0 1000
0.11 0.64
CD276
0.4 0.2 0
-1000 0 1000
0.025 0.67
SLC7A3
0.3 0.15 0
-1000 0 1000
0.0047 0.39
PHACTR4
0.4 0.2 0
-1000 0 1000
0.044 0.59
NRBP1
0.4 0.2 0
-1000 0 1000
0.084 0.75
GPRC5C
0.3 0.15 0
-1000 0 1000
0.0069 0.59
DICER1
0.4 0.2 0
-1000 0 1000
0.034 0.59
THOC3
0.4 0.2 0
-1000 0 1000
0.062 0.72
ECRG4
0.16 0.08 0
-1000 0 1000
3.4e-05 0.29
ZNF385A
0.3 0.15 0
-1000 0 1000
0.0022 0.28
FAM177A1
0.3 0.15 0
-1000 0 1000
0.023 0.56
NEMF
0.3 0.15 0
-1000 0 1000
0.032 0.54
PIAS3
0.2 0.1 0
-1000 0 1000
0.00073 0.42
TRPV4
0.16 0.08 0
-1000 0 1000
5.1e-05 0.3

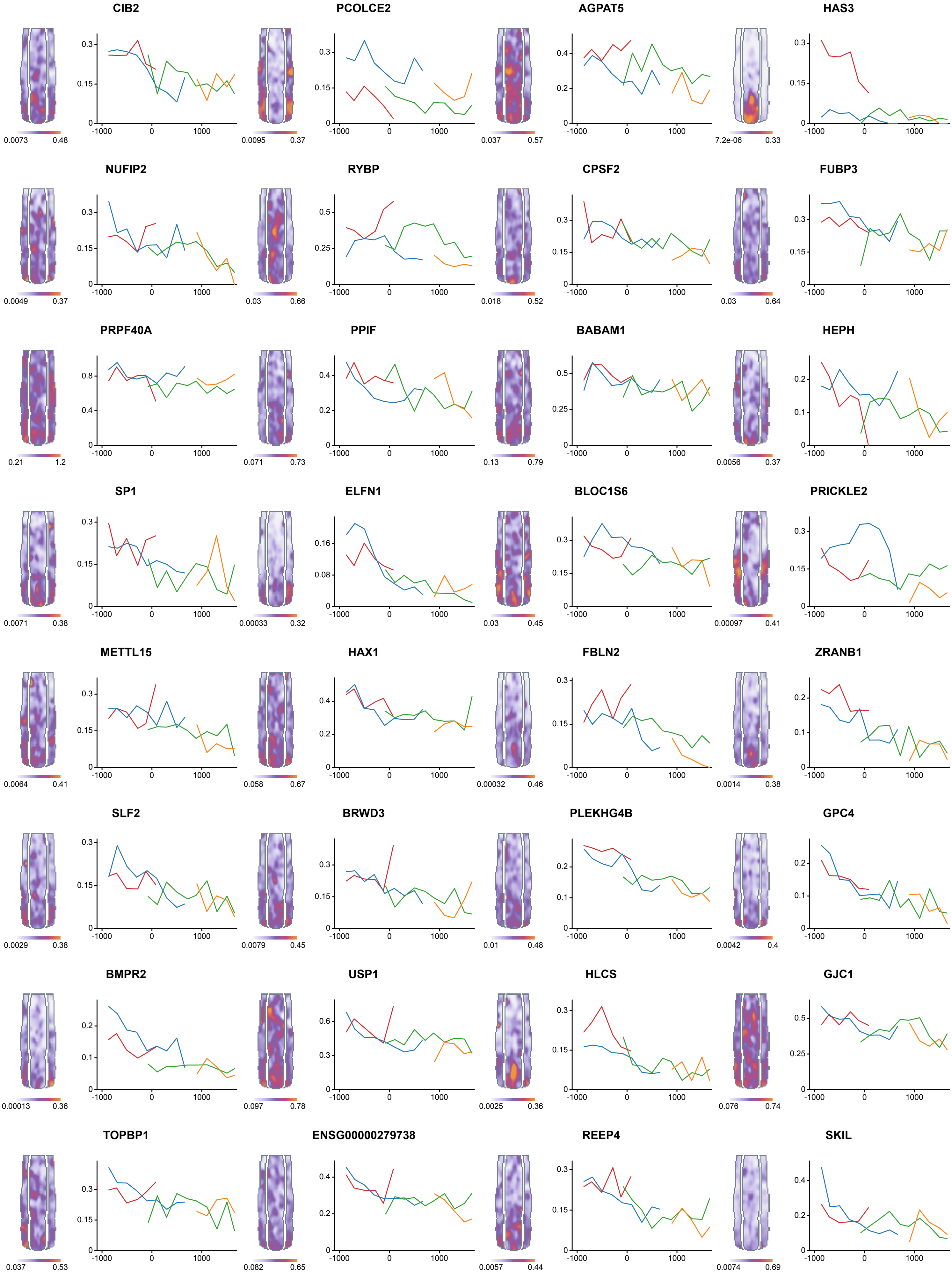

CIB2
0.3 0.15 0
-1000 0 1000
0.0073 0.48
PCOLCE2
0.3 0.15 0
-1000 0 1000
0.0095 0.37
AGPAT5
0.4 0.2 0
-1000 0 1000
0.037 0.57
HAS3
0.3 0.15 0
-1000 0 1000
7.2e-06 0.33
NUFIP2
0.3 0.15 0
-1000 0 1000
0.0049 0.37
RYBP
0.5 0.25 0
-1000 0 1000
0.03 0.66
CPSF2
0.3 0.15 0
-1000 0 1000
0.018 0.52
FUBP3
0.3 0.15 0
-1000 0 1000
0.03 0.64
PRPF40A
0.8 0.4 0
-1000 0 1000
0.21 1.2
PPIF
0.4 0.2 0
-1000 0 1000
0.071 0.73
BABAM1
0.5 0.25 0
-1000 0 1000
0.13 0.79
HEPH
0.2 0.1 0
-1000 0 1000
0.0056 0.37
SP1
0.3 0.15 0
-1000 0 1000
0.0071 0.38
ELFN1
0.16 0.08 0
-1000 0 1000
0.00033 0.32
BLOC1S6
0.3 0.15 0
-1000 0 1000
0.03 0.45
PRICKLE2
0.3 0.15 0
-1000 0 1000
0.00097 0.41
METTL15
0.3 0.15 0
-1000 0 1000
0.0064 0.41
HAX1
0.4 0.2 0
-1000 0 1000
0.058 0.67
FBLN2
0.3 0.15 0
-1000 0 1000
0.00032 0.46
ZRANB1
0.2 0.1 0
-1000 0 1000
0.0014 0.38
SLF2
0.3 0.15 0
-1000 0 1000
0.0029 0.38
BRWD3
0.3 0.15 0
-1000 0 1000
0.0079 0.45
PLEKHG4B
0.2 0.1 0
-1000 0 1000
0.01 0.48
GPC4
0.2 0.1 0
-1000 0 1000
0.0042 0.4
BMPR2
0.2 0.1 0
-1000 0 1000
0.00013 0.36
USP1
0.6 0.3 0
-1000 0 1000
0.097 0.78
HLCS
0.3 0.15 0
-1000 0 1000
0.0025 0.36
GJC1
0.5 0.25 0
-1000 0 1000
0.076 0.74
TOPBP1
0.3 0.15 0
-1000 0 1000
0.037 0.53
ENSG00000279738
0.4 0.2 0
-1000 0 1000
0.082 0.65
REEP4
0.3 0.15 0
-1000 0 1000
0.0057 0.44
SKIL
0.4 0.2 0
-1000 0 1000
0.0074 0.69

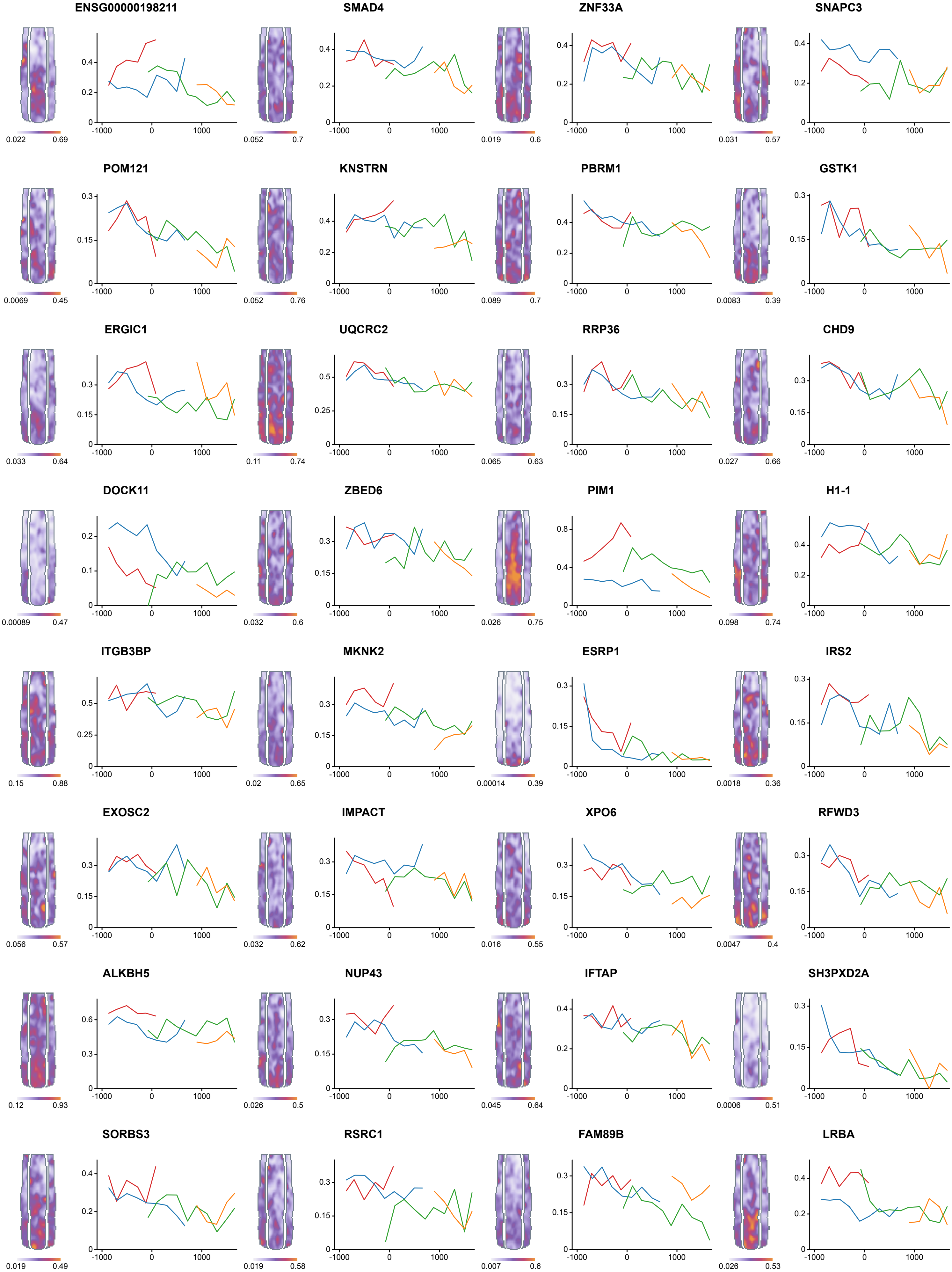

ENSG00000198211
0.4 0.2 0
-1000 0 1000
0.022 0.69
SMAD4
0.4 0.2 0
-1000 0 1000
0.052 0.7
ZNF33A
0.4 0.2 0
-1000 0 1000
0.019 0.6
SNAPC3
0.4 0.2 0
-1000 0 1000
0.031 0.57
POM121
0.3 0.15 0
-1000 0 1000
0.0069 0.45
KNSTRN
0.4 0.2 0
-1000 0 1000
0.052 0.76
PBRM1
0.4 0.2 0
-1000 0 1000
0.089 0.7
GSTK1
0.3 0.15 0
-1000 0 1000
0.0083 0.39
ERGIC1
0.3 0.15 0
-1000 0 1000
0.033 0.64
UQCRC2
0.5 0.25 0
-1000 0 1000
0.11 0.74
RRP36
0.3 0.15 0
-1000 0 1000
0.065 0.63
CHD9
0.3 0.15 0
-1000 0 1000
0.027 0.66
DOCK11
0.2 0.1 0
-1000 0 1000
0.00089 0.47
ZBED6
0.3 0.15 0
-1000 0 1000
0.032 0.6
PIM1
0.8 0.4 0
-1000 0 1000
0.026 0.75
H1-1
0.4 0.2 0
-1000 0 1000
0.098 0.74
ITGB3BP
0.5 0.25 0
-1000 0 1000
0.15 0.88
MKNK2
0.3 0.15 0
-1000 0 1000
0.02 0.65
ESRP1
0.3 0.15 0
-1000 0 1000
0.00014 0.39
IRS2
0.3 0.15 0
-1000 0 1000
0.0018 0.36
EXOSC2
0.3 0.15 0
-1000 0 1000
0.056 0.57
IMPACT
0.3 0.15 0
-1000 0 1000
0.032 0.62
XPO6
0.3 0.15 0
-1000 0 1000
0.016 0.55
RFWD3
0.3 0.15 0
-1000 0 1000
0.0047 0.4
ALKBH5
0.6 0.3 0
-1000 0 1000
0.12 0.93
NUP43
0.3 0.15 0
-1000 0 1000
0.026 0.5
IFTAP
0.4 0.2 0
-1000 0 1000
0.045 0.64
SH3PXD2A
0.3 0.15 0
-1000 0 1000
0.0006 0.51
SORBS3
0.4 0.2 0
-1000 0 1000
0.019 0.49
RSRC1
0.3 0.15 0
-1000 0 1000
0.019 0.58
FAM89B
0.3 0.15 0
-1000 0 1000
0.007 0.6
LRBA
0.4 0.2 0
-1000 0 1000
0.026 0.53

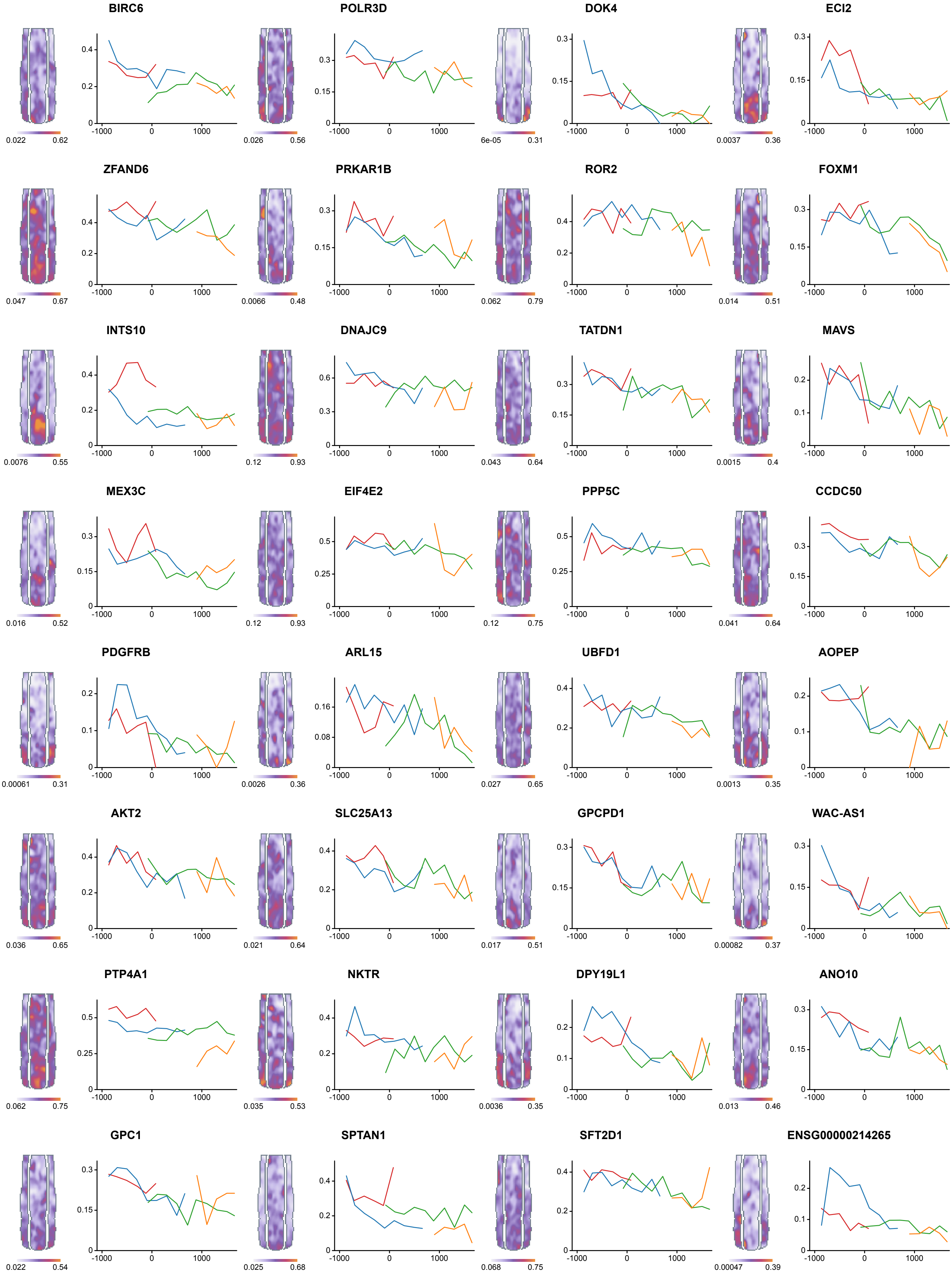

BIRC6
0.4 0.2 0
-1000 0 1000
0.022 0.62
POLR3D
0.3 0.15 0
-1000 0 1000
0.026 0.56
DOK4
0.3 0.15 0
-1000 0 1000
6e-05 0.31
ECI2
0.3 0.15 0
-1000 0 1000
0.0037 0.36
ZFAND6
0.4 0.2 0
-1000 0 1000
0.047 0.67
PRKAR1B
0.3 0.15 0
-1000 0 1000
0.0066 0.48
ROR2
0.4 0.2 0
-1000 0 1000
0.062 0.79
FOXM1
0.3 0.15 0
-1000 0 1000
0.014 0.51
INTS10
0.4 0.2 0
-1000 0 1000
0.0076 0.55
DNAJC9
0.6 0.3 0
-1000 0 1000
0.12 0.93
TATDN1
0.3 0.15 0
-1000 0 1000
0.043 0.64
MAVS
0.2 0.1 0
-1000 0 1000
0.0015 0.4
MEX3C
0.3 0.15 0
-1000 0 1000
0.016 0.52
EIF4E2
0.5 0.25 0
-1000 0 1000
0.12 0.93
PPP5C
0.5 0.25 0
-1000 0 1000
0.12 0.75
CCDC50
0.3 0.15 0
-1000 0 1000
0.041 0.64
PDGFRB
0.2 0.1 0
-1000 0 1000
0.00061 0.31
ARL15
0.16 0.08 0
-1000 0 1000
0.0026 0.36
UBFD1
0.4 0.2 0
-1000 0 1000
0.027 0.65
AOPEP
0.2 0.1 0
-1000 0 1000
0.0013 0.35
AKT2
0.4 0.2 0
-1000 0 1000
0.036 0.65
SLC25A13
0.4 0.2 0
-1000 0 1000
0.021 0.64
GPCPD1
0.3 0.15 0
-1000 0 1000
0.017 0.51
WAC-AS1
0.3 0.15 0
-1000 0 1000
0.00082 0.37
PTP4A1
0.5 0.25 0
-1000 0 1000
0.062 0.75
NKTR
0.4 0.2 0
-1000 0 1000
0.035 0.53
DPY19L1
0.2 0.1 0
-1000 0 1000
0.0036 0.35
ANO10
0.3 0.15 0
-1000 0 1000
0.013 0.46
GPC1
0.3 0.15 0
-1000 0 1000
0.022 0.54
SPTAN1
0.4 0.2 0
-1000 0 1000
0.025 0.68
SFT2D1
0.4 0.2 0
-1000 0 1000
0.068 0.75
ENSG00000214265
0.2 0.1 0
-1000 0 1000
0.00047 0.39

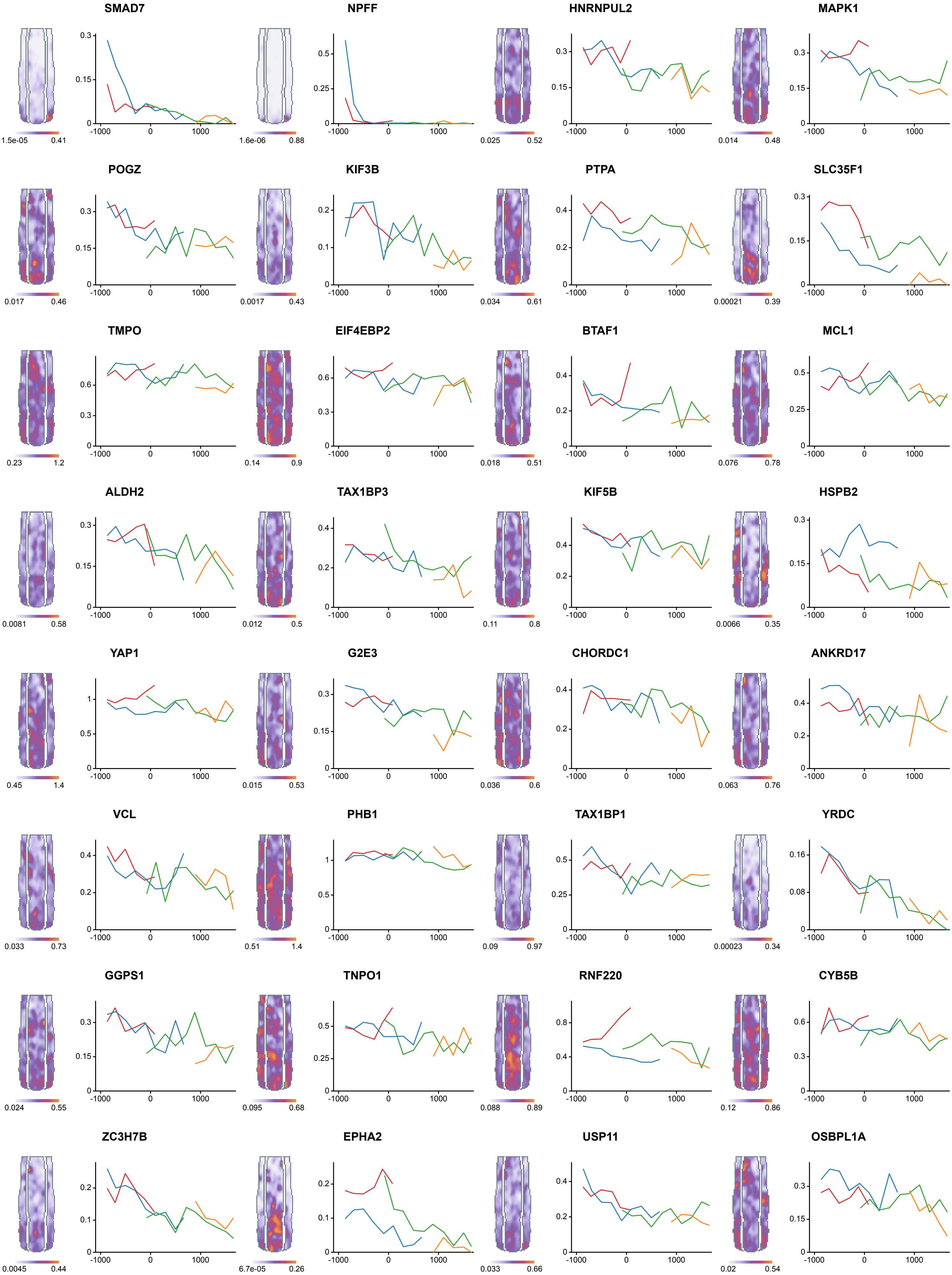

SMAD7
0.3
0.15
0
-1000 0 1000
1.5e-05 0.41

NPFF
0.5
0.25
0
-1000 0 1000
1.6e-06 0.88

HNRNPUL2
0.3
0.15
0
-1000 0 1000
0.025 0.52

MAPK1
0.3
0.15
0
-1000 0 1000
0.014 0.48

POGZ
0.3
0.15
0
-1000 0 1000
0.017 0.46

KIF3B
0.2
0.1
0
-1000 0 1000
0.0017 0.43

PTPA
0.4
0.2
0
-1000 0 1000
0.034 0.61

SLC35F1
0.3
0.15
0
-1000 0 1000
0.00021 0.39

TMPO
0.6
0.3
0
-1000 0 1000
0.23 1.2

EIF4EBP2
0.6
0.3
0
-1000 0 1000
0.14 0.9

BTAF1
0.4
0.2
0
-1000 0 1000
0.018 0.51

MCL1
0.5
0.25
0
-1000 0 1000
0.076 0.78

ALDH2
0.3
0.15
0
-1000 0 1000
0.0081 0.58

TAX1BP3
0.4
0.2
0
-1000 0 1000
0.012 0.5

KIF5B
0.4
0.2
0
-1000 0 1000
0.11 0.8

HSPB2
0.3
0.15
0
-1000 0 1000
0.0066 0.35

YAP1
1
0.5
0
-1000 0 1000
0.45 1.4

G2E3
0.3
0.15
0
-1000 0 1000
0.015 0.53

CHORDC1
0.4
0.2
0
-1000 0 1000
0.036 0.6

ANKRD17
0.4
0.2
0
-1000 0 1000
0.063 0.76

VCL
0.4
0.2
0
-1000 0 1000
0.033 0.73

PHB1
1
0.5
0
-1000 0 1000
0.51 1.4

TAX1BP1
0.5
0.25
0
-1000 0 1000
0.09 0.97

YRDC
0.16
0.08
0
-1000 0 1000
0.00023 0.34

GGPS1
0.3
0.15
0
-1000 0 1000
0.024 0.55

TNPO1
0.5
0.25
0
-1000 0 1000
0.095 0.68

RNF220
0.8
0.4
0
-1000 0 1000
0.088 0.89

CYB5B
0.6
0.3
0
-1000 0 1000
0.12 0.86

ZC3H7B
0.2
0.1
0
-1000 0 1000
0.0045 0.44

EPHA2
0.2
0.1
0
-1000 0 1000
6.7e-05 0.26

USP11
0.4
0.2
0
-1000 0 1000
0.033 0.66

OSBPL1A
0.3
0.15
0
-1000 0 1000
0.02 0.54

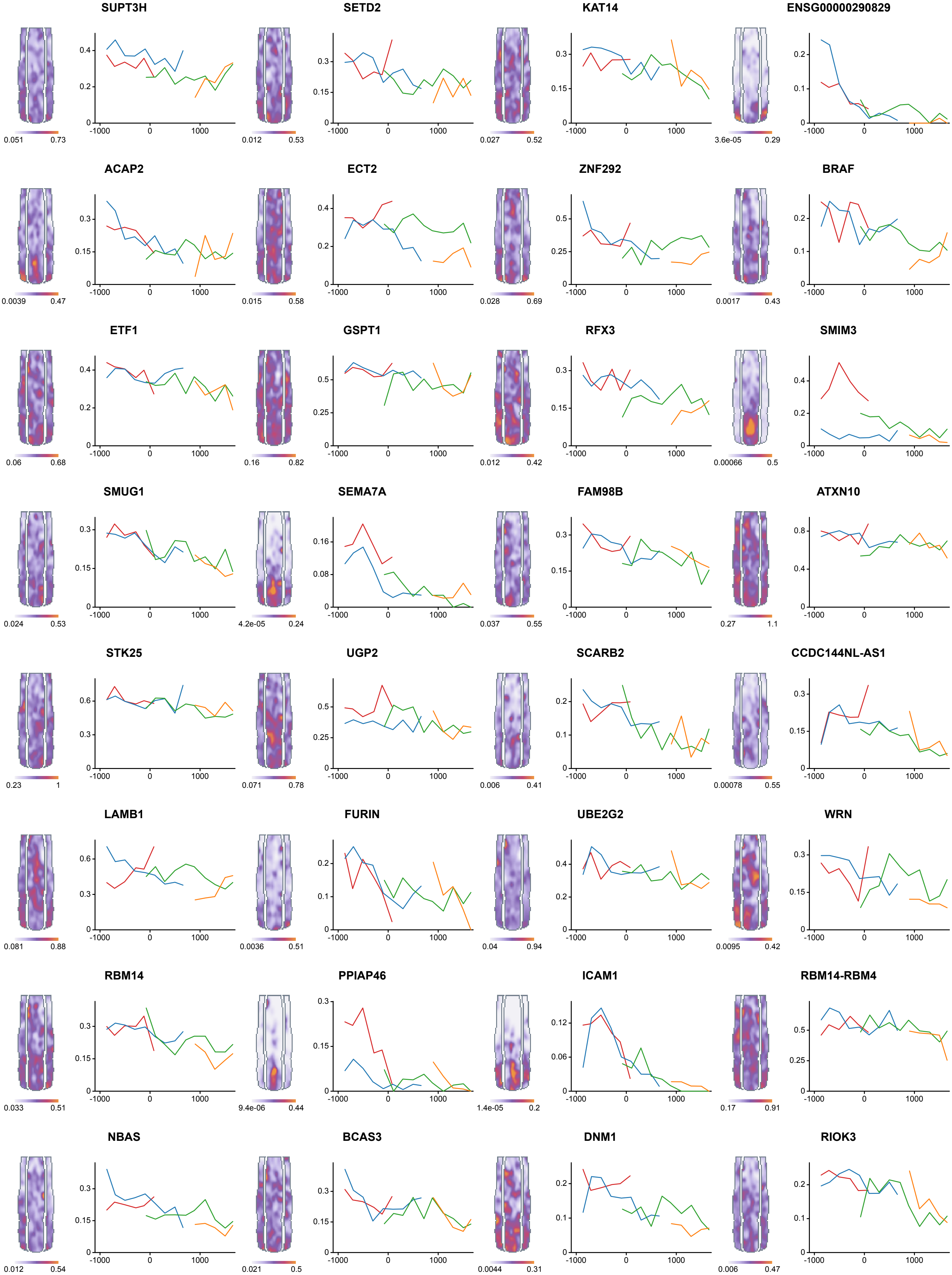

SUPT3H
0.4 0.2 0
-1000 0 1000
0.051 0.73

SETD2
0.3 0.15 0
-1000 0 1000
0.012 0.53

KAT14
0.3 0.15 0
-1000 0 1000
0.027 0.52

ENSG00000290829
0.2 0.1 0
-1000 0 1000
3.6e-05 0.29

ACAP2
0.3 0.15 0
-1000 0 1000
0.0039 0.47

ECT2
0.4 0.2 0
-1000 0 1000
0.015 0.58

ZNF292
0.5 0.25 0
-1000 0 1000
0.028 0.69

BRAF
0.2 0.1 0
-1000 0 1000
0.0017 0.43

ETF1
0.4 0.2 0
-1000 0 1000
0.06 0.68

GSPT1
0.5 0.25 0
-1000 0 1000
0.16 0.82

RFX3
0.3 0.15 0
-1000 0 1000
0.012 0.42

SMIM3
0.4 0.2 0
-1000 0 1000
0.00066 0.5

SMUG1
0.3 0.15 0
-1000 0 1000
0.024 0.53

SEMA7A
0.16 0.08 0
-1000 0 1000
4.2e-05 0.24

FAM98B
0.3 0.15 0
-1000 0 1000
0.037 0.55

ATXN10
0.8 0.4 0
-1000 0 1000
0.27 1.1

STK25
0.6 0.3 0
-1000 0 1000
0.23 1

UGP2
0.5 0.25 0
-1000 0 1000
0.071 0.78

SCARB2
0.2 0.1 0
-1000 0 1000
0.006 0.41

CCDC144NL-AS1
0.3 0.15 0
-1000 0 1000
0.00078 0.55

LAMB1
0.6 0.3 0
-1000 0 1000
0.081 0.88

FURIN
0.2 0.1 0
-1000 0 1000
0.0036 0.51

UBE2G2
0.4 0.2 0
-1000 0 1000
0.04 0.94

WRN
0.3 0.15 0
-1000 0 1000
0.0095 0.42

RBM14
0.3 0.15 0
-1000 0 1000
0.033 0.51

PPIAP46
0.3 0.15 0
-1000 0 1000
9.4e-06 0.44

ICAM1
0.12 0.06 0
-1000 0 1000
1.4e-05 0.2

RBM14-RBM4
0.5 0.25 0
-1000 0 1000
0.17 0.91

NBAS
0.3 0.15 0
-1000 0 1000
0.012 0.54

BCAS3
0.3 0.15 0
-1000 0 1000
0.021 0.5

DNM1
0.2 0.1 0
-1000 0 1000
0.0044 0.31

RIOK3
0.2 0.1 0
-1000 0 1000
0.006 0.47

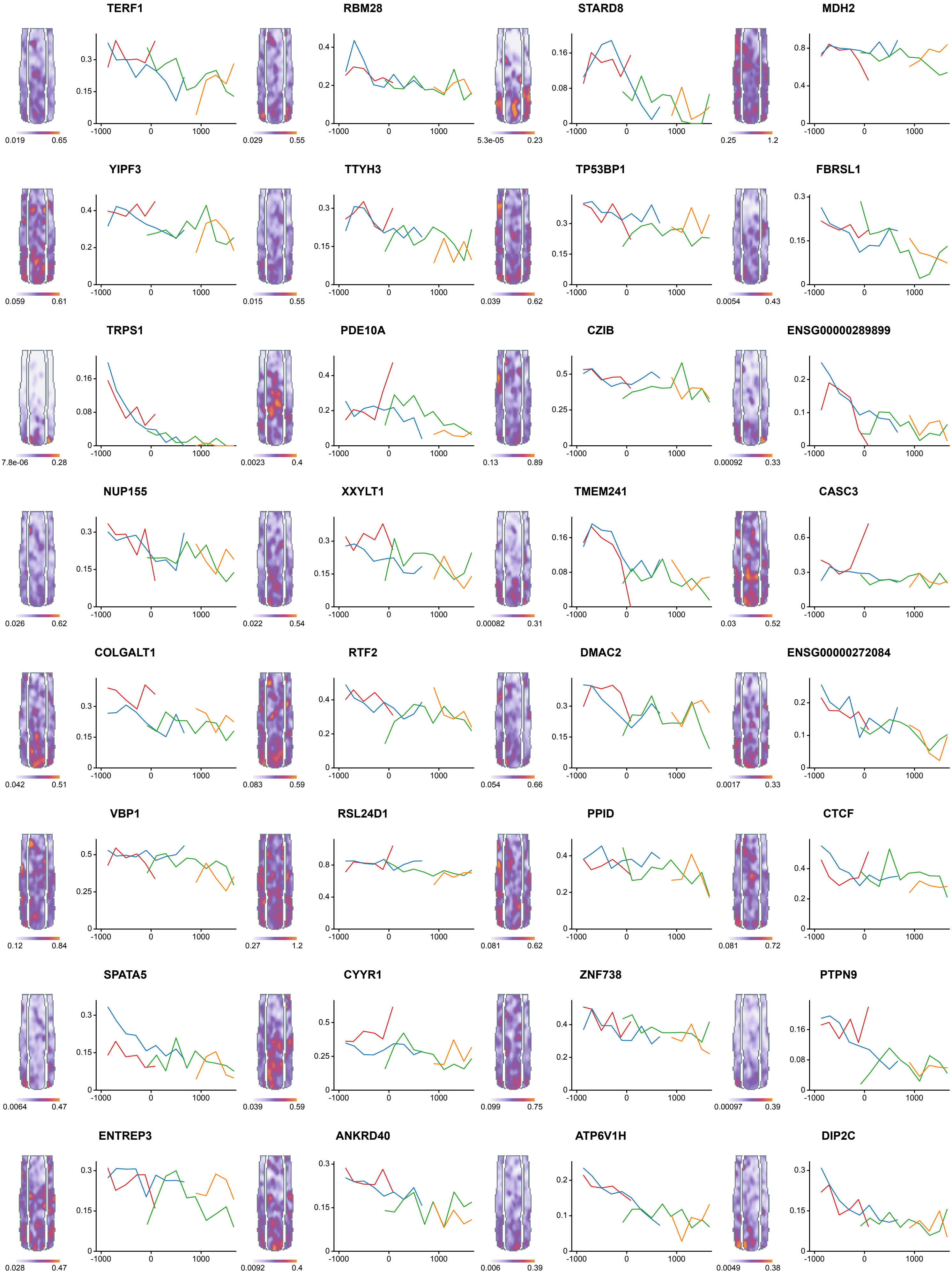

TERF1
0.3
0.15
0
-1000 0 1000
0.019 0.65
RBM28
0.4
0.2
0
-1000 0 1000
0.029 0.55
STARD8
0.16
0.08
0
-1000 0 1000
5.3e-05 0.23
MDH2
0.8
0.4
0
-1000 0 1000
0.25 1.2
YIPF3
0.4
0.2
0
-1000 0 1000
0.059 0.61
TTYH3
0.3
0.15
0
-1000 0 1000
0.015 0.55
TP53BP1
0.3
0.15
0
-1000 0 1000
0.039 0.62
FBRSL1
0.3
0.15
0
-1000 0 1000
0.0054 0.43
TRPS1
0.16
0.08
0
-1000 0 1000
7.8e-06 0.28
PDE10A
0.4
0.2
0
-1000 0 1000
0.0023 0.4
CZIB
0.5
0.25
0
-1000 0 1000
0.13 0.89
ENSG00000289899
0.2
0.1
0
-1000 0 1000
0.00092 0.33
NUP155
0.3
0.15
0
-1000 0 1000
0.026 0.62
XXYLT1
0.3
0.15
0
-1000 0 1000
0.022 0.54
TMEM241
0.16
0.08
0
-1000 0 1000
0.00082 0.31
CASC3
0.6
0.3
0
-1000 0 1000
0.03 0.52
COLGALT1
0.3
0.15
0
-1000 0 1000
0.042 0.51
RTF2
0.4
0.2
0
-1000 0 1000
0.083 0.59
DMAC2
0.3
0.15
0
-1000 0 1000
0.054 0.66
ENSG00000272084
0.2
0.1
0
-1000 0 1000
0.0017 0.33
VBP1
0.5
0.25
0
-1000 0 1000
0.12 0.84
RSL24D1
0.8
0.4
0
-1000 0 1000
0.27 1.2
PPID
0.4
0.2
0
-1000 0 1000
0.081 0.62
CTCF
0.4
0.2
0
-1000 0 1000
0.081 0.72
SPATA5
0.3
0.15
0
-1000 0 1000
0.0064 0.47
CYYR1
0.5
0.25
0
-1000 0 1000
0.039 0.59
ZNF738
0.4
0.2
0
-1000 0 1000
0.099 0.75
PTPN9
0.16
0.08
0
-1000 0 1000
0.00097 0.39
ENTREP3
0.3
0.15
0
-1000 0 1000
0.028 0.47
ANKRD40
0.3
0.15
0
-1000 0 1000
0.0092 0.4
ATP6V1H
0.2
0.1
0
-1000 0 1000
0.006 0.39
DIP2C
0.3
0.15
0
-1000 0 1000
0.0049 0.38

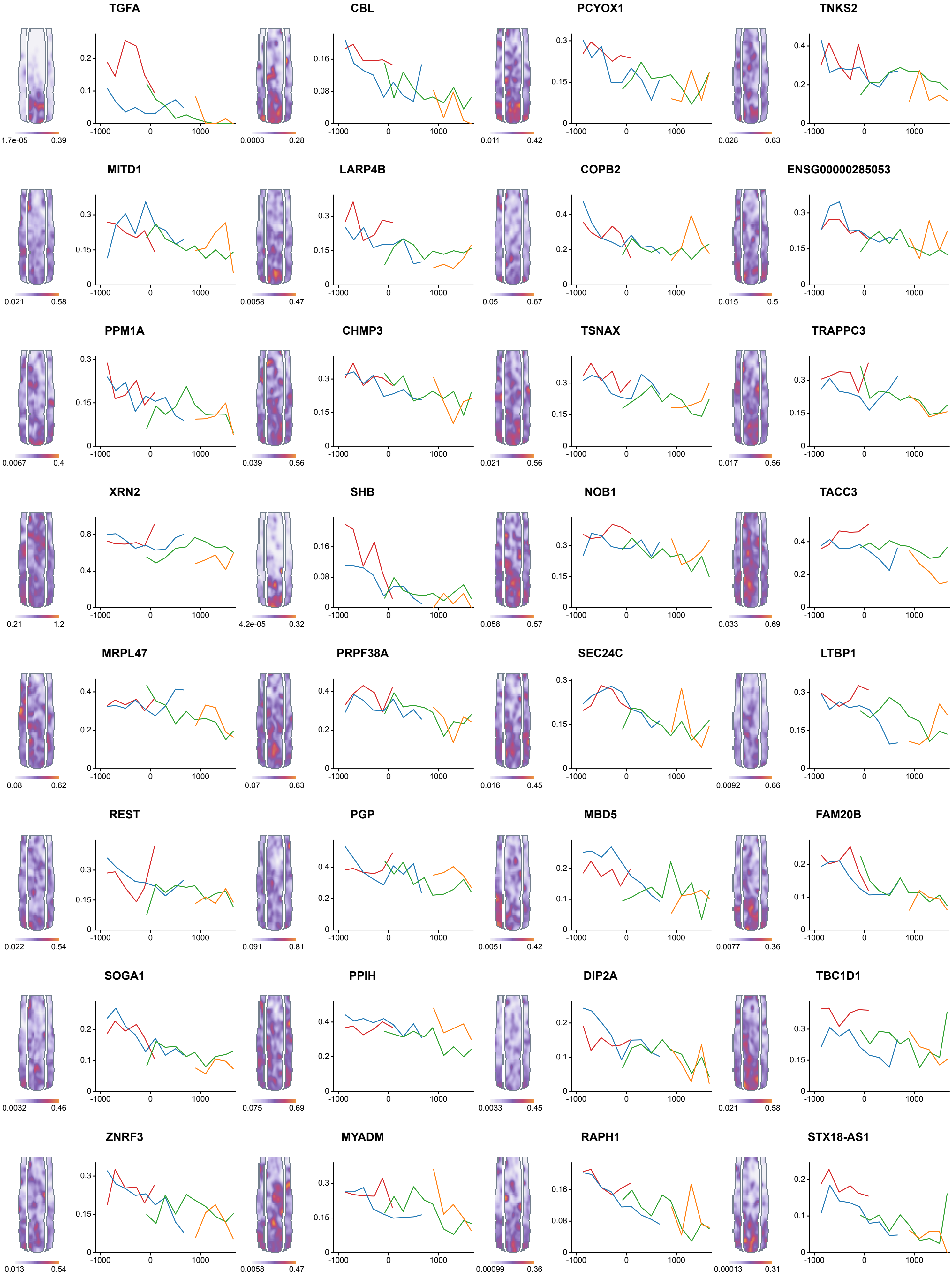

TGFA
0.2
0.1
0
-1000 0 1000
1.7e-05 0.39
CBL
0.16
0.08
0
-1000 0 1000
0.0003 0.28
PCYOX1
0.3
0.15
0
-1000 0 1000
0.011 0.42
TNKS2
0.4
0.2
0
-1000 0 1000
0.028 0.63
MITD1
0.3
0.15
0
-1000 0 1000
0.021 0.58
LARP4B
0.3
0.15
0
-1000 0 1000
0.0058 0.47
COPB2
0.4
0.2
0
-1000 0 1000
0.05 0.67
ENSG00000285053
0.3
0.15
0
-1000 0 1000
0.015 0.5
PPM1A
0.3
0.15
0
-1000 0 1000
0.0067 0.4
CHMP3
0.3
0.15
0
-1000 0 1000
0.039 0.56
TSNAX
0.3
0.15
0
-1000 0 1000
0.021 0.56
TRAPPC3
0.3
0.15
0
-1000 0 1000
0.017 0.56
XRN2
0.8
0.4
0
-1000 0 1000
0.21 1.2
SHB
0.16
0.08
0
-1000 0 1000
4.2e-05 0.32
NOB1
0.3
0.15
0
-1000 0 1000
0.058 0.57
TACC3
0.4
0.2
0
-1000 0 1000
0.033 0.69
MRPL47
0.4
0.2
0
-1000 0 1000
0.08 0.62
PRPF38A
0.4
0.2
0
-1000 0 1000
0.07 0.63
SEC24C
0.3
0.15
0
-1000 0 1000
0.016 0.45
LTBP1
0.3
0.15
0
-1000 0 1000
0.0092 0.66
REST
0.3
0.15
0
-1000 0 1000
0.022 0.54
PGP
0.4
0.2
0
-1000 0 1000
0.091 0.81
MBD5
0.2
0.1
0
-1000 0 1000
0.0051 0.42
FAM20B
0.2
0.1
0
-1000 0 1000
0.0077 0.36
SOGA1
0.2
0.1
0
-1000 0 1000
0.0032 0.46
PPIH
0.4
0.2
0
-1000 0 1000
0.075 0.69
DIP2A
0.2
0.1
0
-1000 0 1000
0.0033 0.45
TBC1D1
0.3
0.15
0
-1000 0 1000
0.021 0.58
ZNRF3
0.3
0.15
0
-1000 0 1000
0.013 0.54
MYADM
0.3
0.15
0
-1000 0 1000
0.0058 0.47
RAPH1
0.16
0.08
0
-1000 0 1000
0.00099 0.36
STX18-AS1
0.2
0.1
0
-1000 0 1000
0.00013 0.31

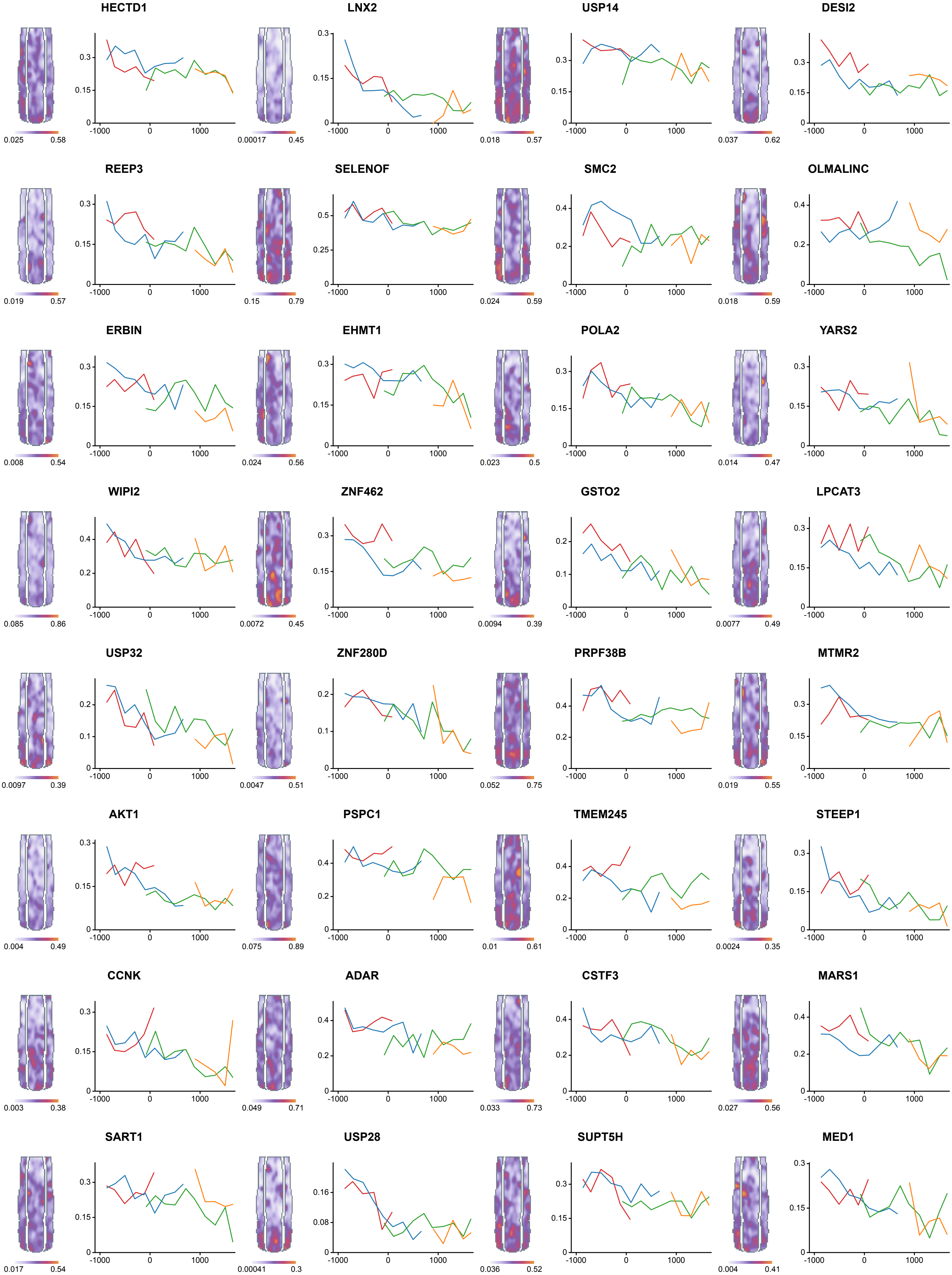

HECTD1
0.3
0.15
0
-1000 0 1000
0.025 0.58
LNX2
0.3
0.15
0
-1000 0 1000
0.00017 0.45
USP14
0.3
0.15
0
-1000 0 1000
0.018 0.57
DESI2
0.3
0.15
0
-1000 0 1000
0.037 0.62
REEP3
0.3
0.15
0
-1000 0 1000
0.019 0.57
SELENOF
0.5
0.25
0
-1000 0 1000
0.15 0.79
SMC2
0.4
0.2
0
-1000 0 1000
0.024 0.59
OLMALINC
0.4
0.2
0
-1000 0 1000
0.018 0.59
ERBIN
0.3
0.15
0
-1000 0 1000
0.008 0.54
EHMT1
0.3
0.15
0
-1000 0 1000
0.024 0.56
POLA2
0.3
0.15
0
-1000 0 1000
0.023 0.5
YARS2
0.3
0.15
0
-1000 0 1000
0.014 0.47
WIPI2
0.4
0.2
0
-1000 0 1000
0.085 0.86
ZNF462
0.3
0.15
0
-1000 0 1000
0.0072 0.45
GSTO2
0.2
0.1
0
-1000 0 1000
0.0094 0.39
LPCAT3
0.3
0.15
0
-1000 0 1000
0.0077 0.49
USP32
0.2
0.1
0
-1000 0 1000
0.0097 0.39
ZNF280D
0.2
0.1
0
-1000 0 1000
0.0047 0.51
PRPF38B
0.4
0.2
0
-1000 0 1000
0.052 0.75
MTMR2
0.3
0.15
0
-1000 0 1000
0.019 0.55
AKT1
0.3
0.15
0
-1000 0 1000
0.004 0.49
PSPC1
0.4
0.2
0
-1000 0 1000
0.075 0.89
TMEM245
0.4
0.2
0
-1000 0 1000
0.01 0.61
STEEP1
0.3
0.15
0
-1000 0 1000
0.0024 0.35
CCNK
0.3
0.15
0
-1000 0 1000
0.003 0.38
ADAR
0.4
0.2
0
-1000 0 1000
0.049 0.71
CSTF3
0.4
0.2
0
-1000 0 1000
0.033 0.73
MARS1
0.4
0.2
0
-1000 0 1000
0.027 0.56
SART1
0.3
0.15
0
-1000 0 1000
0.017 0.54
USP28
0.16
0.08
0
-1000 0 1000
0.00041 0.3
SUPT5H
0.3
0.15
0
-1000 0 1000
0.036 0.52
MED1
0.3
0.15
0
-1000 0 1000
0.004 0.41

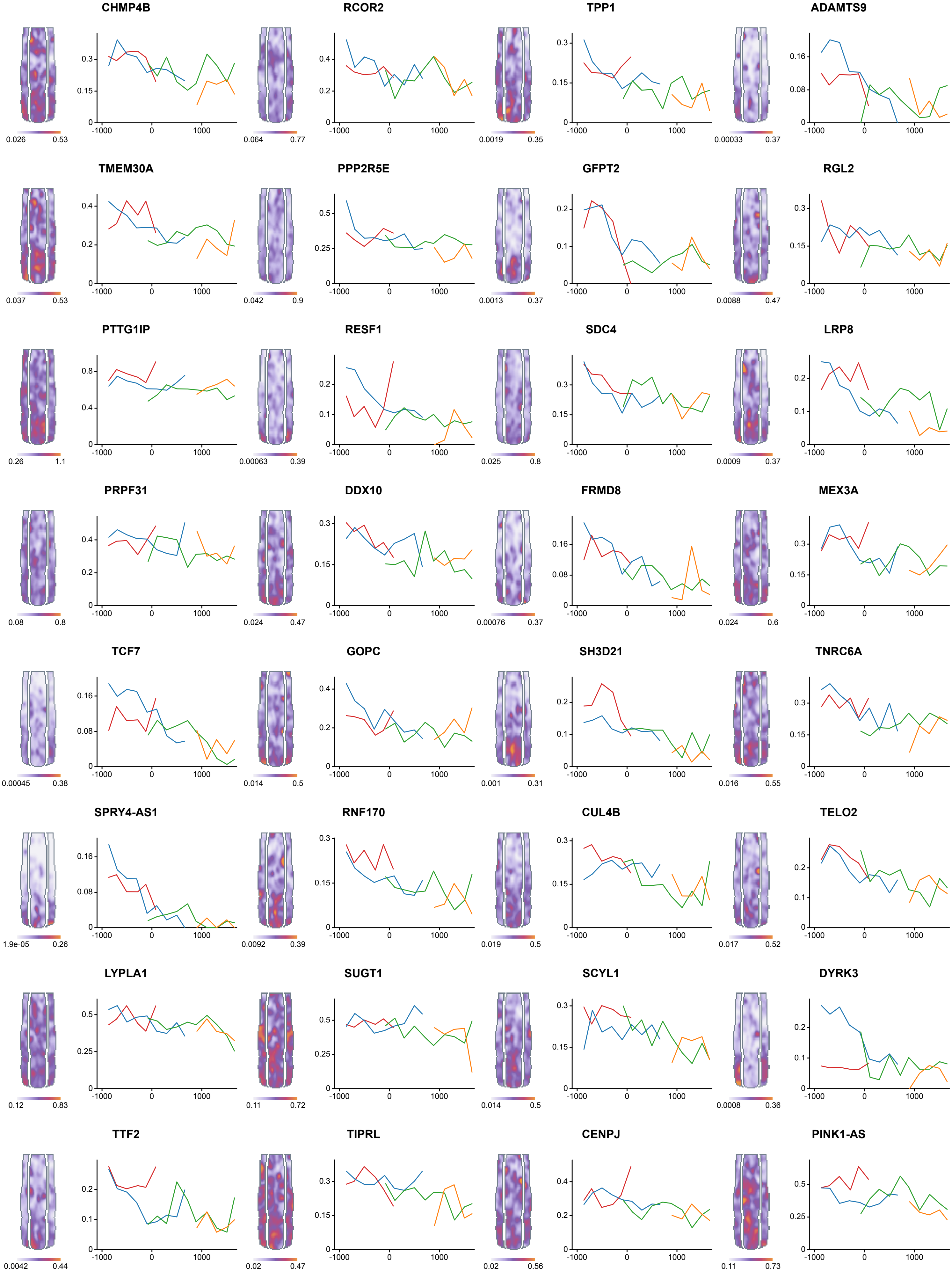

CHMP4B
0.3
0.15
0
-1000 0 1000
0.026 0.53
RCOR2
0.4
0.2
0
-1000 0 1000
0.064 0.77
TPP1
0.3
0.15
0
-1000 0 1000
0.0019 0.35
ADAMTS9
0.16
0.08
0
-1000 0 1000
0.00033 0.37
TMEM30A
0.4
0.2
0
-1000 0 1000
0.037 0.53
PPP2R5E
0.5
0.25
0
-1000 0 1000
0.042 0.9
GFPT2
0.2
0.1
0
-1000 0 1000
0.0013 0.37
RGL2
0.3
0.15
0
-1000 0 1000
0.0088 0.47
PTTG1IP
0.8
0.4
0
-1000 0 1000
0.26 1.1
RESF1
0.2
0.1
0
-1000 0 1000
0.00063 0.39
SDC4
0.3
0.15
0
-1000 0 1000
0.025 0.8
LRP8
0.2
0.1
0
-1000 0 1000
0.0009 0.37
PRPF31
0.4
0.2
0
-1000 0 1000
0.08 0.8
DDX10
0.3
0.15
0
-1000 0 1000
0.024 0.47
FRMD8
0.16
0.08
0
-1000 0 1000
0.00076 0.37
MEX3A
0.3
0.15
0
-1000 0 1000
0.024 0.6
TCF7
0.16
0.08
0
-1000 0 1000
0.00045 0.38
GOPC
0.4
0.2
0
-1000 0 1000
0.014 0.5
SH3D21
0.2
0.1
0
-1000 0 1000
0.001 0.31
TNRC6A
0.3
0.15
0
-1000 0 1000
0.016 0.55
SPRY4-AS1
0.16
0.08
0
-1000 0 1000
1.9e-05 0.26
RNF170
0.3
0.15
0
-1000 0 1000
0.0092 0.39
CUL4B
0.3
0.15
0
-1000 0 1000
0.019 0.5
TELO2
0.2
0.1
0
-1000 0 1000
0.017 0.52
LYPLA1
0.5
0.25
0
-1000 0 1000
0.12 0.83
SUGT1
0.5
0.25
0
-1000 0 1000
0.11 0.72
SCYL1
0.3
0.15
0
-1000 0 1000
0.014 0.5
DYRK3
0.2
0.1
0
-1000 0 1000
0.0008 0.36
TTF2
0.2
0.1
0
-1000 0 1000
0.0042 0.44
TIPRL
0.3
0.15
0
-1000 0 1000
0.02 0.47
CENPJ
0.4
0.2
0
-1000 0 1000
0.02 0.56
PINK1-AS
0.5
0.25
0
-1000 0 1000
0.11 0.73

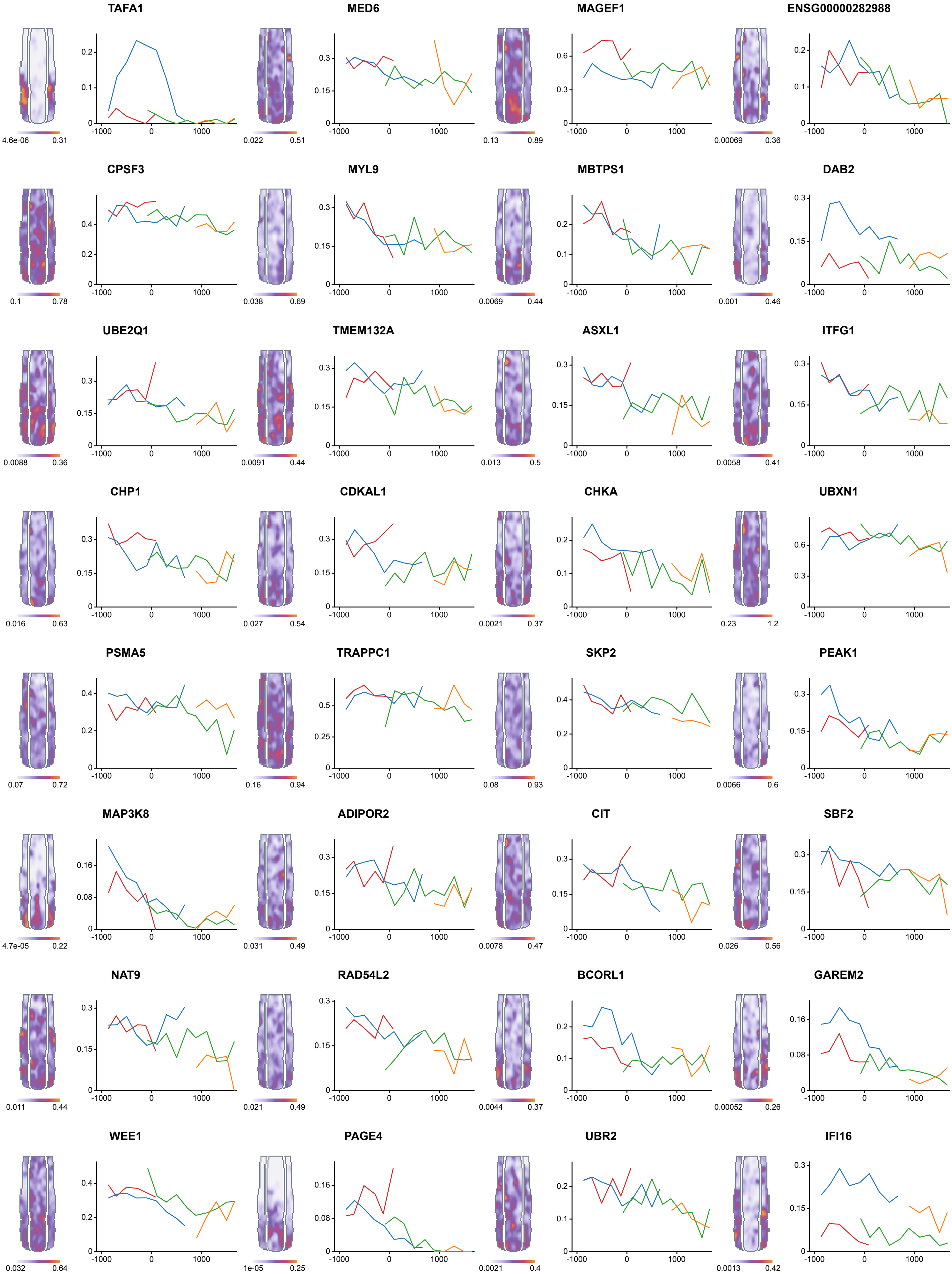

TAFA1
0.2 0.1 0
-1000 0 1000
4.6e-06 0.31
MED6
0.3 0.15 0
-1000 0 1000
0.022 0.51
MAGEF1
0.6 0.3 0
-1000 0 1000
0.13 0.89
ENSG00000282988
0.2 0.1 0
-1000 0 1000
0.00069 0.36
CPSF3
0.4 0.2 0
-1000 0 1000
0.1 0.78
MYL9
0.3 0.15 0
-1000 0 1000
0.038 0.69
MBTPS1
0.2 0.1 0
-1000 0 1000
0.0069 0.44
DAB2
0.3 0.15 0
-1000 0 1000
0.001 0.46
UBE2Q1
0.3 0.15 0
-1000 0 1000
0.0088 0.36
TMEM132A
0.3 0.15 0
-1000 0 1000
0.0091 0.44
ASXL1
0.3 0.15 0
-1000 0 1000
0.013 0.5
ITFG1
0.3 0.15 0
-1000 0 1000
0.0058 0.41
CHP1
0.3 0.15 0
-1000 0 1000
0.016 0.63
CDKAL1
0.3 0.15 0
-1000 0 1000
0.027 0.54
CHKA
0.2 0.1 0
-1000 0 1000
0.0021 0.37
UBXN1
0.6 0.3 0
-1000 0 1000
0.23 1.2
PSMA5
0.4 0.2 0
-1000 0 1000
0.07 0.72
TRAPPC1
0.5 0.25 0
-1000 0 1000
0.16 0.94
SKP2
0.4 0.2 0
-1000 0 1000
0.08 0.93
PEAK1
0.3 0.15 0
-1000 0 1000
0.0066 0.6
MAP3K8
0.16 0.08 0
-1000 0 1000
4.7e-05 0.22
ADIPOR2
0.3 0.15 0
-1000 0 1000
0.031 0.49
CIT
0.3 0.15 0
-1000 0 1000
0.0078 0.47
SBF2
0.3 0.15 0
-1000 0 1000
0.026 0.56
NAT9
0.3 0.15 0
-1000 0 1000
0.011 0.44
RAD54L2
0.3 0.15 0
-1000 0 1000
0.021 0.49
BCORL1
0.2 0.1 0
-1000 0 1000
0.0044 0.37
GAREM2
0.16 0.08 0
-1000 0 1000
0.00052 0.26
WEE1
0.4 0.2 0
-1000 0 1000
0.032 0.64
PAGE4
0.16 0.08 0
-1000 0 1000
1e-05 0.25
UBR2
0.2 0.1 0
-1000 0 1000
0.0021 0.4
IFI16
0.3 0.15 0
-1000 0 1000
0.0013 0.42

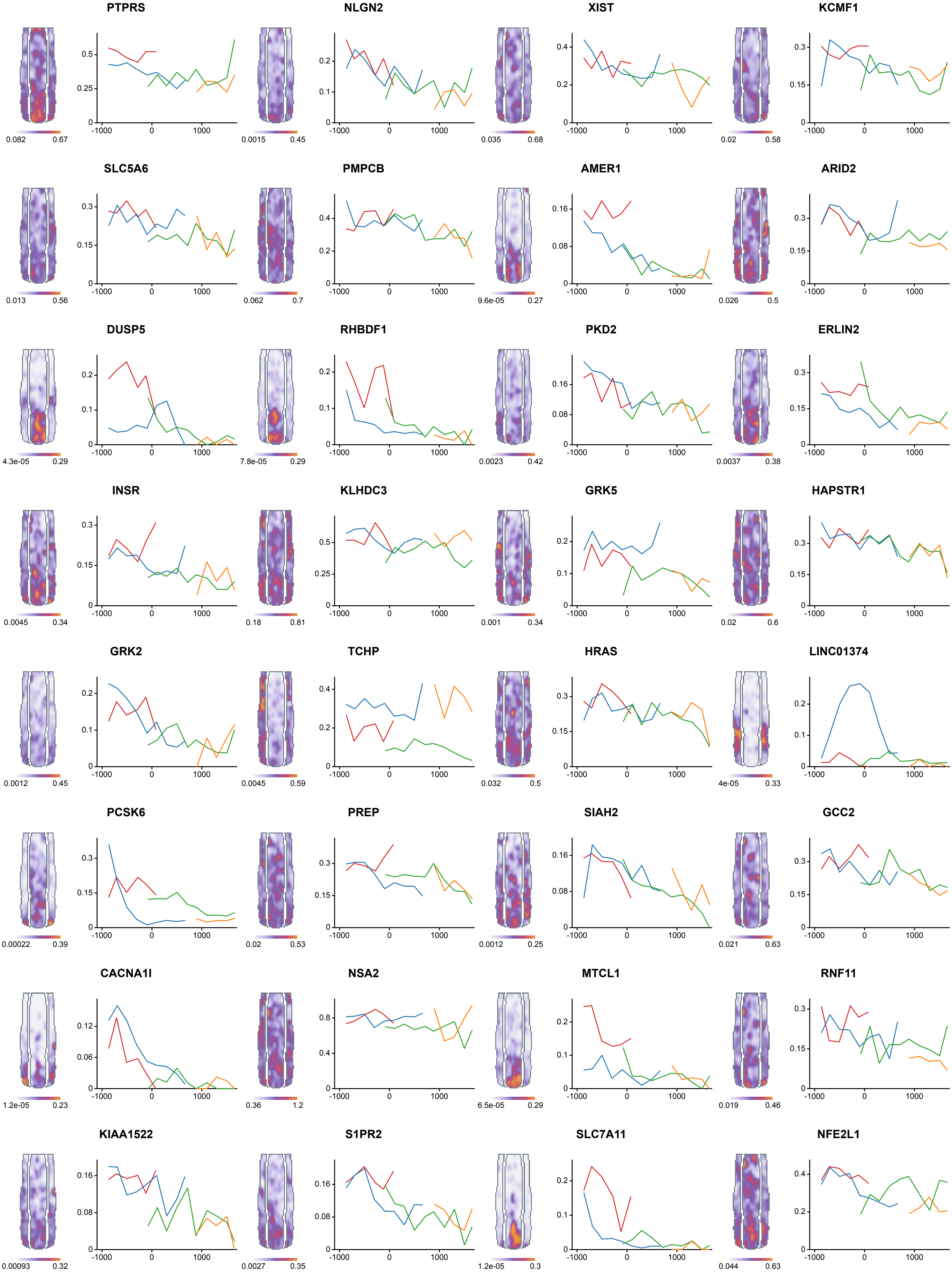

PTPRS
0.5 0.25 0
-1000 0 1000
0.082 0.67

NLGN2
0.2 0.1 0
-1000 0 1000
0.0015 0.45

XIST
0.4 0.2 0
-1000 0 1000
0.035 0.68

KCMF1
0.3 0.15 0
-1000 0 1000
0.02 0.58

SLC5A6
0.3 0.15 0
-1000 0 1000
0.013 0.56

PMPCB
0.4 0.2 0
-1000 0 1000
0.062 0.7

AMER1
0.16 0.08 0
-1000 0 1000
9.6e-05 0.27

ARID2
0.3 0.15 0
-1000 0 1000
0.026 0.5

DUSP5
0.2 0.1 0
-1000 0 1000
4.3e-05 0.29

RHBDF1
0.2 0.1 0
-1000 0 1000
7.8e-05 0.29

PKD2
0.16 0.08 0
-1000 0 1000
0.0023 0.42

ERLIN2
0.3 0.15 0
-1000 0 1000
0.0037 0.38

INSR
0.3 0.15 0
-1000 0 1000
0.0045 0.34

KLHDC3
0.5 0.25 0
-1000 0 1000
0.18 0.81

GRK5
0.2 0.1 0
-1000 0 1000
0.001 0.34

HAPSTR1
0.3 0.15 0
-1000 0 1000
0.02 0.6

GRK2
0.2 0.1 0
-1000 0 1000
0.0012 0.45

TCHP
0.4 0.2 0
-1000 0 1000
0.0045 0.59

HRAS
0.3 0.15 0
-1000 0 1000
0.032 0.5

LINC01374
0.2 0.1 0
-1000 0 1000
4e-05 0.33

PCSK6
0.3 0.15 0
-1000 0 1000
0.00022 0.39

PREP
0.3 0.15 0
-1000 0 1000
0.02 0.53

SIAH2
0.16 0.08 0
-1000 0 1000
0.0012 0.25

GCC2
0.3 0.15 0
-1000 0 1000
0.021 0.63

CACNA1I
0.12 0.06 0
-1000 0 1000
1.2e-05 0.23

NSA2
0.8 0.4 0
-1000 0 1000
0.36 1.2

MTCL1
0.2 0.1 0
-1000 0 1000
6.5e-05 0.29

RNF11
0.3 0.15 0
-1000 0 1000
0.019 0.46

KIAA1522
0.16 0.08 0
-1000 0 1000
0.00093 0.32

S1PR2
0.16 0.08 0
-1000 0 1000
0.0027 0.35

SLC7A11
0.2 0.1 0
-1000 0 1000
1.2e-05 0.3

NFE2L1
0.4 0.2 0
-1000 0 1000
0.044 0.63

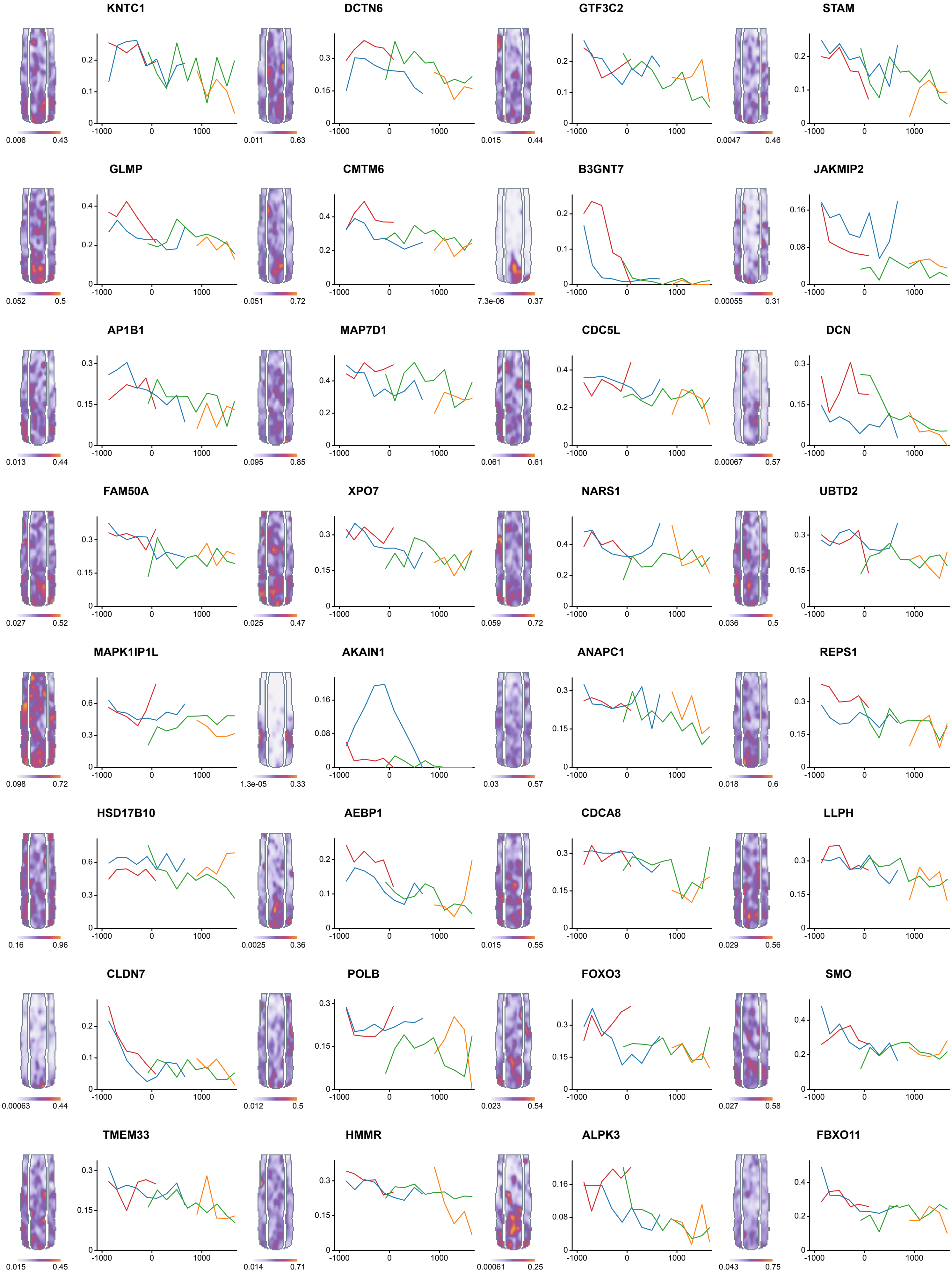

KNTC1
0.2
0.1
0
-1000 0 1000
0.006 0.43
DCTN6
0.3
0.15
0
-1000 0 1000
0.011 0.63
GTF3C2
0.2
0.1
0
-1000 0 1000
0.015 0.44
STAM
0.2
0.1
0
-1000 0 1000
0.0047 0.46
GLMP
0.4
0.2
0
-1000 0 1000
0.052 0.5
CMTM6
0.4
0.2
0
-1000 0 1000
0.051 0.72
B3GNT7
0.2
0.1
0
-1000 0 1000
7.3e-06 0.37
JAKMIP2
0.16
0.08
0
-1000 0 1000
0.00055 0.31
AP1B1
0.3
0.15
0
-1000 0 1000
0.013 0.44
MAP7D1
0.4
0.2
0
-1000 0 1000
0.095 0.85
CDC5L
0.4
0.2
0
-1000 0 1000
0.061 0.61
DCN
0.3
0.15
0
-1000 0 1000
0.00067 0.57
FAM50A
0.3
0.15
0
-1000 0 1000
0.027 0.52
XPO7
0.3
0.15
0
-1000 0 1000
0.025 0.47
NARS1
0.4
0.2
0
-1000 0 1000
0.059 0.72
UBTD2
0.3
0.15
0
-1000 0 1000
0.036 0.5
MAPK1IP1L
0.6
0.3
0
-1000 0 1000
0.098 0.72
AKAIN1
0.16
0.08
0
-1000 0 1000
1.3e-05 0.33
ANAPC1
0.3
0.15
0
-1000 0 1000
0.03 0.57
REPS1
0.3
0.15
0
-1000 0 1000
0.018 0.6
HSD17B10
0.6
0.3
0
-1000 0 1000
0.16 0.96
AEBP1
0.2
0.1
0
-1000 0 1000
0.0025 0.36
CDCA8
0.3
0.15
0
-1000 0 1000
0.015 0.55
LLPH
0.3
0.15
0
-1000 0 1000
0.029 0.56
CLDN7
0.2
0.1
0
-1000 0 1000
0.00063 0.44
POLB
0.3
0.15
0
-1000 0 1000
0.012 0.5
FOXO3
0.3
0.15
0
-1000 0 1000
0.023 0.54
SMO
0.4
0.2
0
-1000 0 1000
0.027 0.58
TMEM33
0.3
0.15
0
-1000 0 1000
0.015 0.45
HMMR
0.3
0.15
0
-1000 0 1000
0.014 0.71
ALPK3
0.16
0.08
0
-1000 0 1000
0.00061 0.25
FBXO11
0.4
0.2
0
-1000 0 1000
0.043 0.75

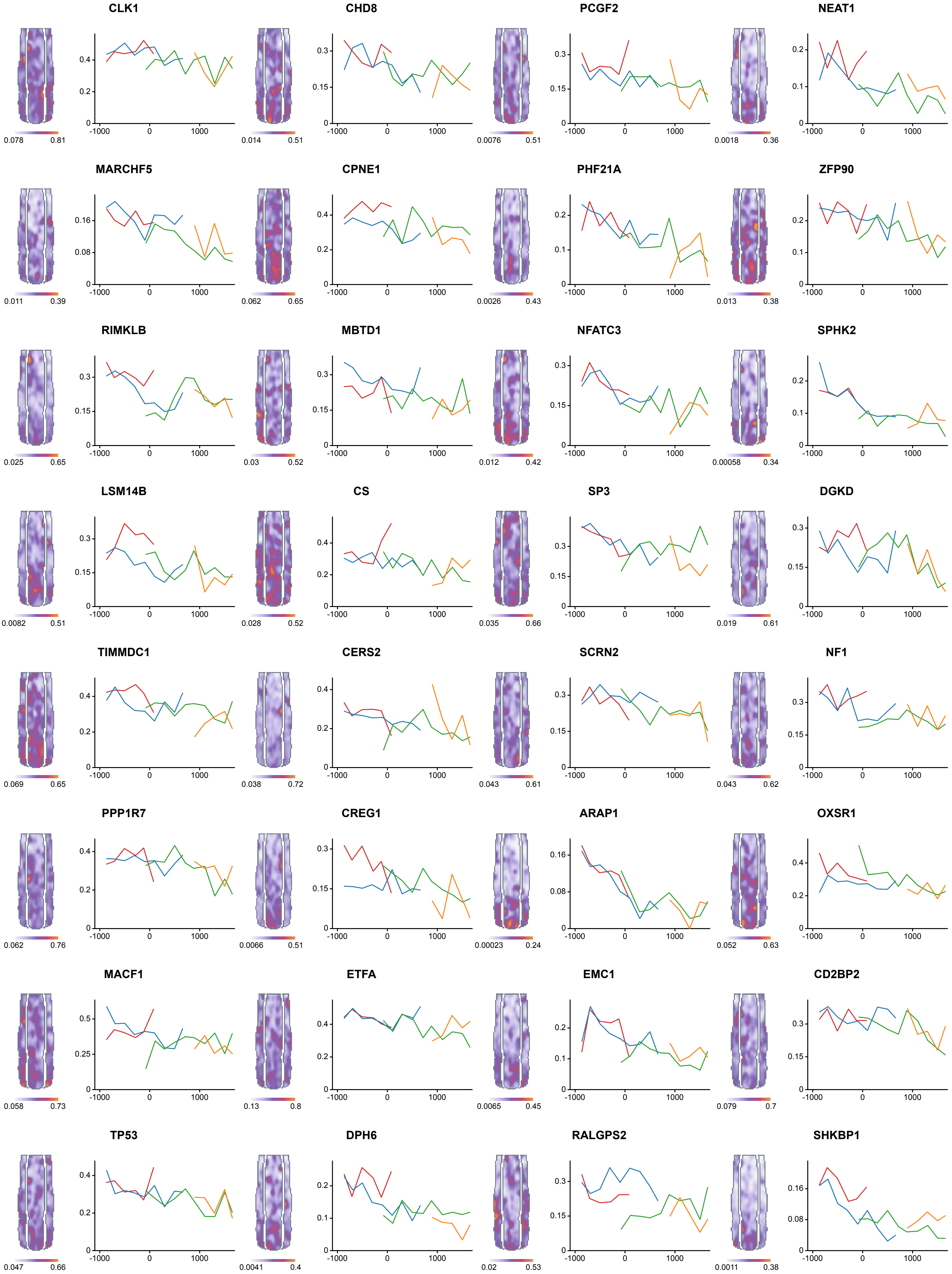

CLK1
0.4 0.2 0
-1000 0 1000
0.078 0.81
CHD8
0.3 0.15 0
-1000 0 1000
0.014 0.51
PCGF2
0.3 0.15 0
-1000 0 1000
0.0076 0.51
NEAT1
0.2 0.1 0
-1000 0 1000
0.0018 0.36
MARCHF5
0.16 0.08 0
-1000 0 1000
0.011 0.39
CPNE1
0.4 0.2 0
-1000 0 1000
0.062 0.65
PHF21A
0.2 0.1 0
-1000 0 1000
0.0026 0.43
ZFP90
0.2 0.1 0
-1000 0 1000
0.013 0.38
RIMKLB
0.3 0.15 0
-1000 0 1000
0.025 0.65
MBTD1
0.3 0.15 0
-1000 0 1000
0.03 0.52
NFATC3
0.3 0.15 0
-1000 0 1000
0.012 0.42
SPHK2
0.2 0.1 0
-1000 0 1000
0.00058 0.34
LSM14B
0.3 0.15 0
-1000 0 1000
0.0082 0.51
CS
0.4 0.2 0
-1000 0 1000
0.028 0.52
SP3
0.3 0.15 0
-1000 0 1000
0.035 0.66
DGKD
0.3 0.15 0
-1000 0 1000
0.019 0.61
TIMMDC1
0.4 0.2 0
-1000 0 1000
0.069 0.65
CERS2
0.4 0.2 0
-1000 0 1000
0.038 0.72
SCRN2
0.3 0.15 0
-1000 0 1000
0.043 0.61
NF1
0.3 0.15 0
-1000 0 1000
0.043 0.62
PPP1R7
0.4 0.2 0
-1000 0 1000
0.062 0.76
CREG1
0.3 0.15 0
-1000 0 1000
0.0066 0.51
ARAP1
0.16 0.08 0
-1000 0 1000
0.00023 0.24
OXSR1
0.4 0.2 0
-1000 0 1000
0.052 0.63
MACF1
0.5 0.25 0
-1000 0 1000
0.058 0.73
ETFA
0.4 0.2 0
-1000 0 1000
0.13 0.8
EMC1
0.2 0.1 0
-1000 0 1000
0.0065 0.45
CD2BP2
0.3 0.15 0
-1000 0 1000
0.079 0.7
TP53
0.4 0.2 0
-1000 0 1000
0.047 0.66
DPH6
0.2 0.1 0
-1000 0 1000
0.0041 0.4
RALGPS2
0.3 0.15 0
-1000 0 1000
0.02 0.53
SHKBP1
0.16 0.08 0
-1000 0 1000
0.0011 0.38

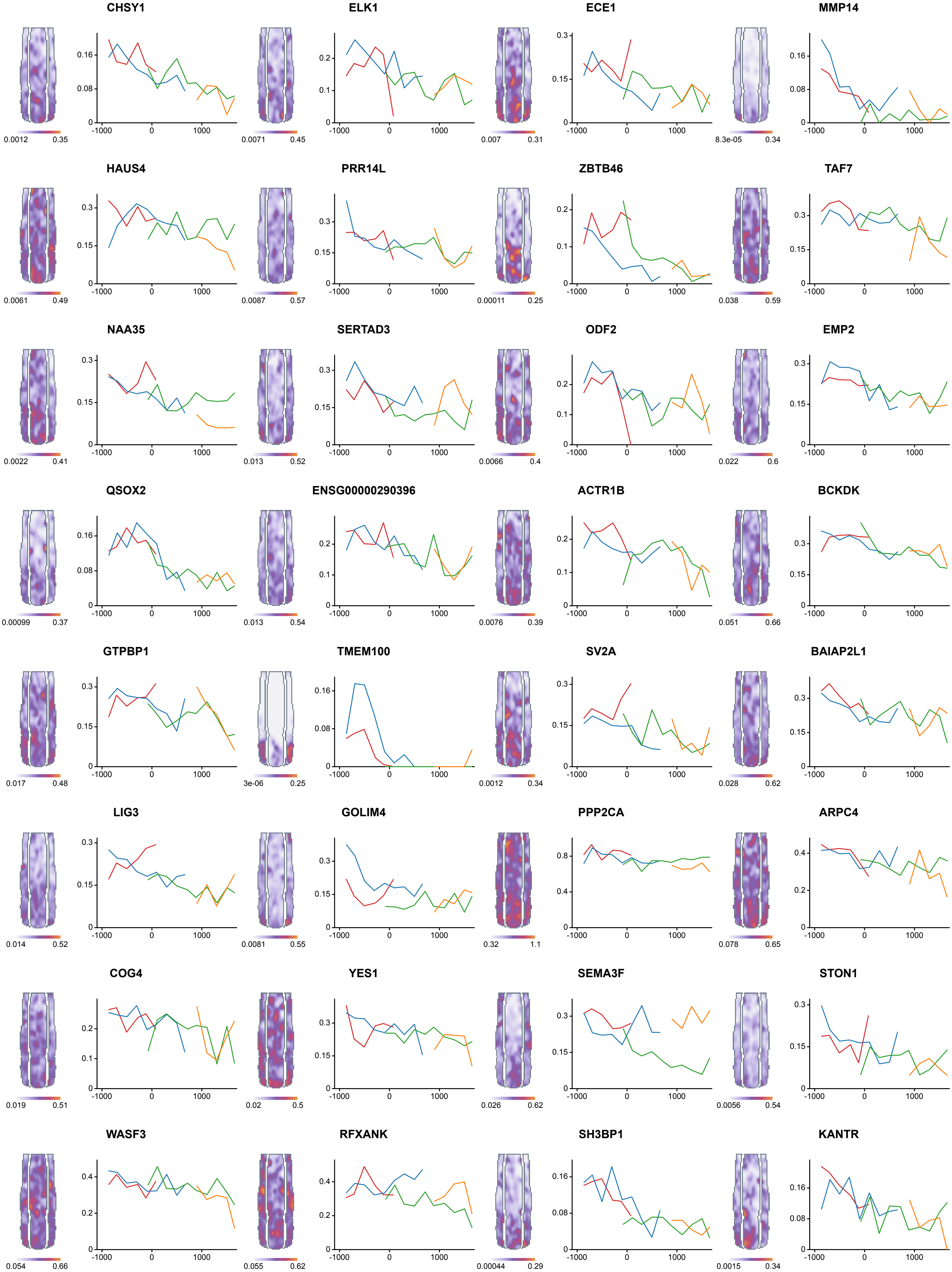

CHSY1
0.16
0.08
0
-1000 0 1000
0.0012 0.35

ELK1
0.2
0.1
0
-1000 0 1000
0.0071 0.45

ECE1
0.3
0.15
0
-1000 0 1000
0.007 0.31

MMP14
0.16
0.08
0
-1000 0 1000
8.3e-05 0.34

HAUS4
0.3
0.15
0
-1000 0 1000
0.0061 0.49

PRR14L
0.3
0.15
0
-1000 0 1000
0.0087 0.57

ZBTB46
0.2
0.1
0
-1000 0 1000
0.00011 0.25

TAF7
0.3
0.15
0
-1000 0 1000
0.038 0.59

NAA35
0.3
0.15
0
-1000 0 1000
0.0022 0.41

SERTAD3
0.3
0.15
0
-1000 0 1000
0.013 0.52

ODF2
0.2
0.1
0
-1000 0 1000
0.0066 0.4

EMP2
0.3
0.15
0
-1000 0 1000
0.022 0.6

QSOX2
0.16
0.08
0
-1000 0 1000
0.00099 0.37

ENSG00000290396
0.2
0.1
0
-1000 0 1000
0.013 0.54

ACTR1B
0.2
0.1
0
-1000 0 1000
0.0076 0.39

BCKDK
0.3
0.15
0
-1000 0 1000
0.051 0.66

GTPBP1
0.3
0.15
0
-1000 0 1000
0.017 0.48

TMEM100
0.16
0.08
0
-1000 0 1000
3e-06 0.25

SV2A
0.3
0.15
0
-1000 0 1000
0.0012 0.34

BAIAP2L1
0.3
0.15
0
-1000 0 1000
0.028 0.62

LIG3
0.3
0.15
0
-1000 0 1000
0.014 0.52

GOLIM4
0.3
0.15
0
-1000 0 1000
0.0081 0.55

PPP2CA
0.8
0.4
0
-1000 0 1000
0.32 1.1

ARPC4
0.4
0.2
0
-1000 0 1000
0.078 0.65

COG4
0.2
0.1
0
-1000 0 1000
0.019 0.51

YES1
0.3
0.15
0
-1000 0 1000
0.02 0.5

SEMA3F
0.3
0.15
0
-1000 0 1000
0.026 0.62

STON1
0.3
0.15
0
-1000 0 1000
0.0056 0.54

WASF3
0.4
0.2
0
-1000 0 1000
0.054 0.66

RFXANK
0.4
0.2
0
-1000 0 1000
0.055 0.62

SH3BP1
0.16
0.08
0
-1000 0 1000
0.00044 0.29

KANTR
0.16
0.08
0
-1000 0 1000
0.0015 0.34

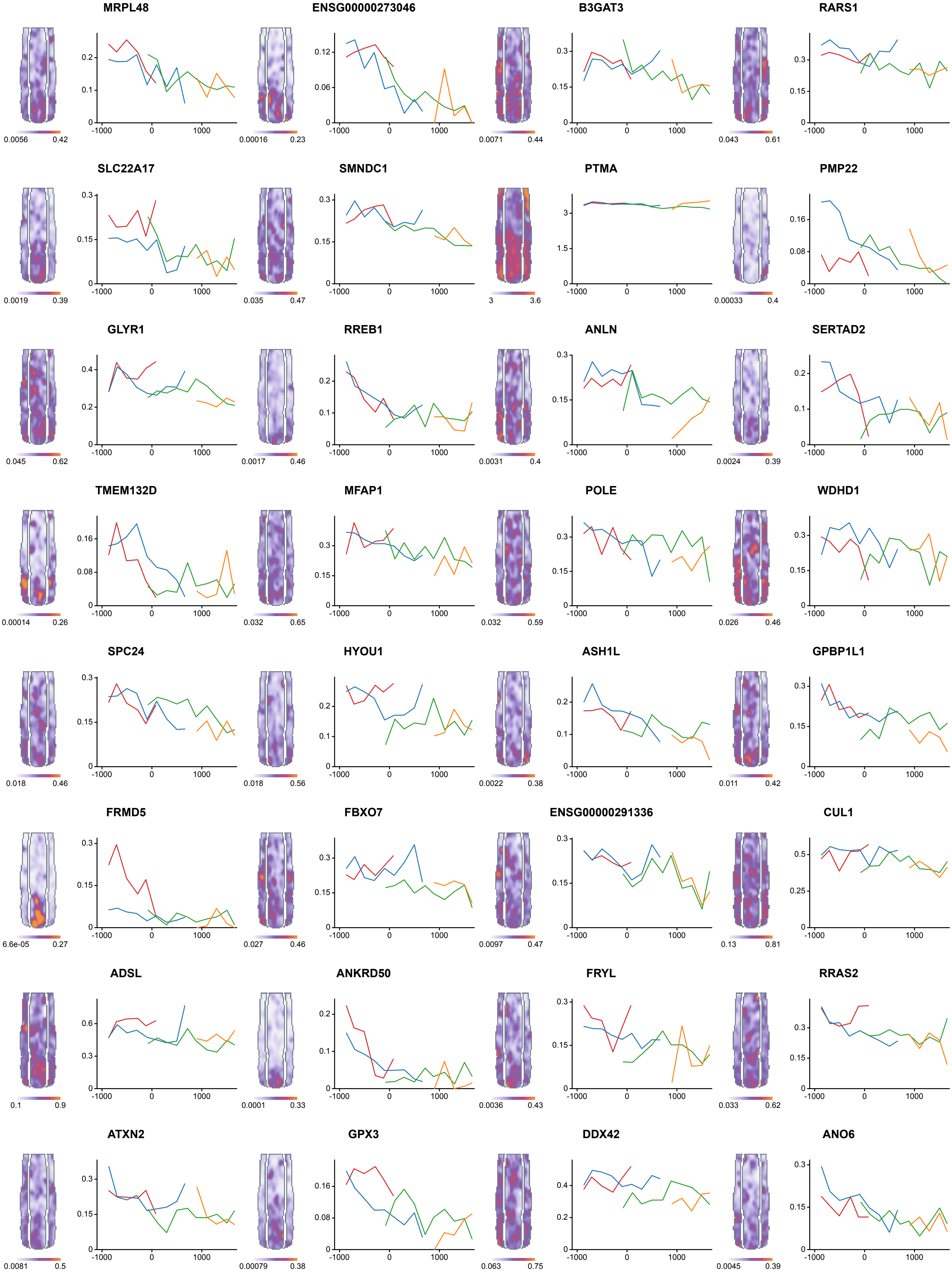

MRPL48
0.2 0.1 0
-1000 0 1000
0.0056 0.42
ENSG00000273046
0.12 0.06 0
-1000 0 1000
0.00016 0.23
B3GAT3
0.3 0.15 0
-1000 0 1000
0.0071 0.44
RARS1
0.3 0.15 0
-1000 0 1000
0.043 0.61
SLC22A17
0.3 0.15 0
-1000 0 1000
0.0019 0.39
SMNDC1
0.3 0.15 0
-1000 0 1000
0.035 0.47
PTMA
3 1.5 0
-1000 0 1000
3 3.6
PMP22
0.16 0.08 0
-1000 0 1000
0.00033 0.4
GLYR1
0.4 0.2 0
-1000 0 1000
0.045 0.62
RREB1
0.2 0.1 0
-1000 0 1000
0.0017 0.46
ANLN
0.3 0.15 0
-1000 0 1000
0.0031 0.4
SERTAD2
0.2 0.1 0
-1000 0 1000
0.0024 0.39
TMEM132D
0.16 0.08 0
-1000 0 1000
0.00014 0.26
MFAP1
0.3 0.15 0
-1000 0 1000
0.032 0.65
POLE
0.3 0.15 0
-1000 0 1000
0.032 0.59
WDHD1
0.3 0.15 0
-1000 0 1000
0.026 0.46
SPC24
0.3 0.15 0
-1000 0 1000
0.018 0.46
HYOU1
0.2 0.1 0
-1000 0 1000
0.018 0.56
ASH1L
0.2 0.1 0
-1000 0 1000
0.0022 0.38
GPBP1L1
0.3 0.15 0
-1000 0 1000
0.011 0.42
FRMD5
0.3 0.15 0
-1000 0 1000
6.6e-05 0.27
FBXO7
0.3 0.15 0
-1000 0 1000
0.027 0.46
ENSG00000291336
0.3 0.15 0
-1000 0 1000
0.0097 0.47
CUL1
0.5 0.25 0
-1000 0 1000
0.13 0.81
ADSL
0.6 0.3 0
-1000 0 1000
0.1 0.9
ANKRD50
0.2 0.1 0
-1000 0 1000
0.0001 0.33
FRYL
0.3 0.15 0
-1000 0 1000
0.0036 0.43
RRAS2
0.3 0.15 0
-1000 0 1000
0.033 0.62
ATXN2
0.3 0.15 0
-1000 0 1000
0.0081 0.5
GPX3
0.16 0.08 0
-1000 0 1000
0.00079 0.38
DDX42
0.4 0.2 0
-1000 0 1000
0.063 0.75
ANO6
0.3 0.15 0
-1000 0 1000
0.0045 0.39

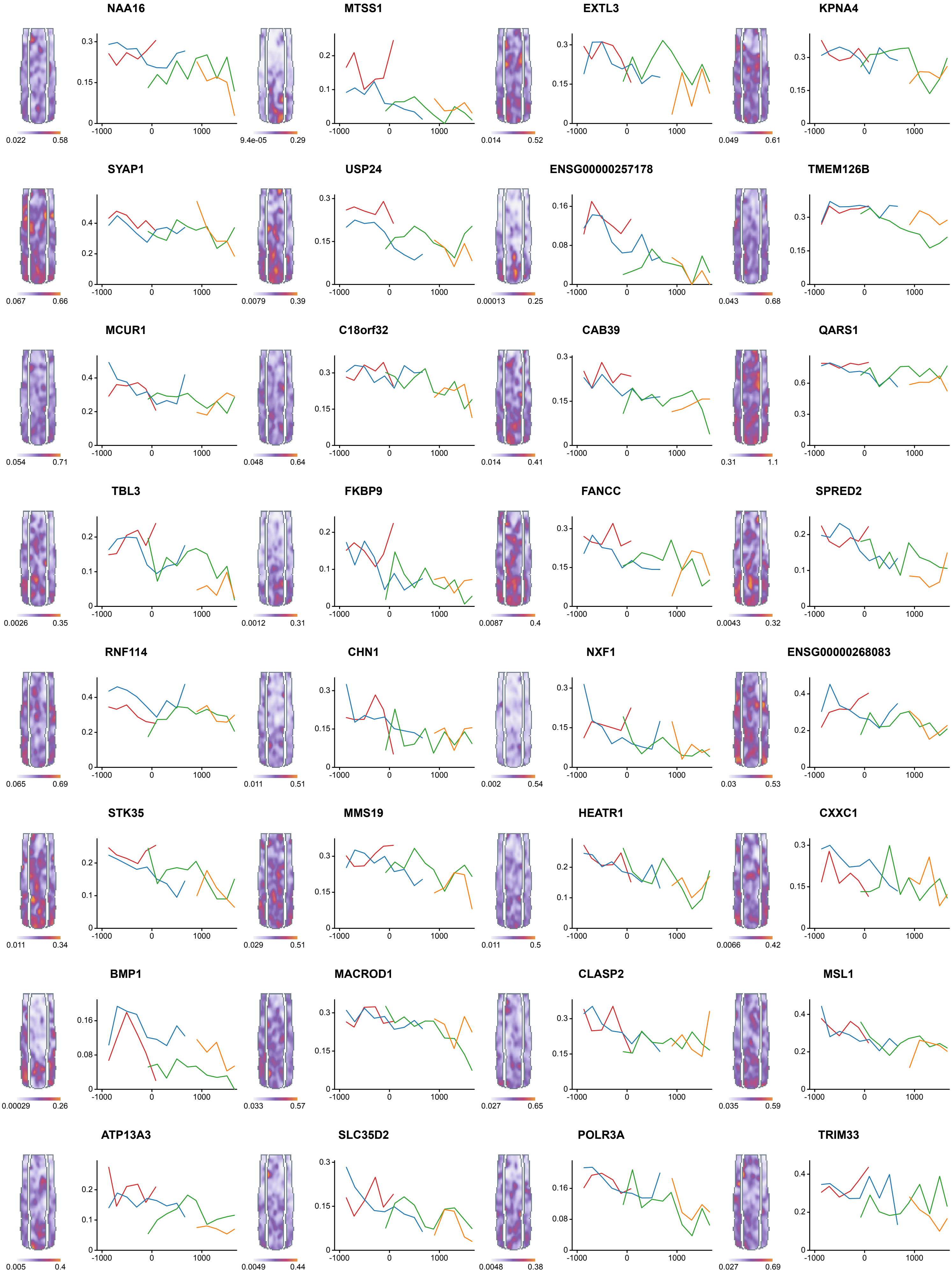

NAA16
0.3
0.15
0
-1000 0 1000
0.022 0.58
MTSS1
0.2
0.1
0
-1000 0 1000
9.4e-05 0.29
EXTL3
0.3
0.15
0
-1000 0 1000
0.014 0.52
KPNA4
0.3
0.15
0
-1000 0 1000
0.049 0.61
SYAP1
0.4
0.2
0
-1000 0 1000
0.067 0.66
USP24
0.3
0.15
0
-1000 0 1000
0.0079 0.39
ENSG00000257178
0.16
0.08
0
-1000 0 1000
0.00013 0.25
TMEM126B
0.3
0.15
0
-1000 0 1000
0.043 0.68
MCUR1
0.4
0.2
0
-1000 0 1000
0.054 0.71
C18orf32
0.3
0.15
0
-1000 0 1000
0.048 0.64
CAB39
0.3
0.15
0
-1000 0 1000
0.014 0.41
QARS1
0.6
0.3
0
-1000 0 1000
0.31 1.1
TBL3
0.2
0.1
0
-1000 0 1000
0.0026 0.35
FKBP9
0.2
0.1
0
-1000 0 1000
0.0012 0.31
FANCC
0.3
0.15
0
-1000 0 1000
0.0087 0.4
SPRED2
0.2
0.1
0
-1000 0 1000
0.0043 0.32
RNF114
0.4
0.2
0
-1000 0 1000
0.065 0.69
CHN1
0.3
0.15
0
-1000 0 1000
0.011 0.51
NXF1
0.3
0.15
0
-1000 0 1000
0.002 0.54
ENSG00000268083
0.4
0.2
0
-1000 0 1000
0.03 0.53
STK35
0.2
0.1
0
-1000 0 1000
0.011 0.34
MMS19
0.3
0.15
0
-1000 0 1000
0.029 0.51
HEATR1
0.2
0.1
0
-1000 0 1000
0.011 0.5
CXXC1
0.3
0.15
0
-1000 0 1000
0.0066 0.42
BMP1
0.16
0.08
0
-1000 0 1000
0.00029 0.26
MACROD1
0.3
0.15
0
-1000 0 1000
0.033 0.57
CLASP2
0.3
0.15
0
-1000 0 1000
0.027 0.65
MSL1
0.4
0.2
0
-1000 0 1000
0.035 0.59
ATP13A3
0.2
0.1
0
-1000 0 1000
0.005 0.4
SLC35D2
0.3
0.15
0
-1000 0 1000
0.0049 0.44
POLR3A
0.16
0.08
0
-1000 0 1000
0.0048 0.38
TRIM33
0.4
0.2
0
-1000 0 1000
0.027 0.69

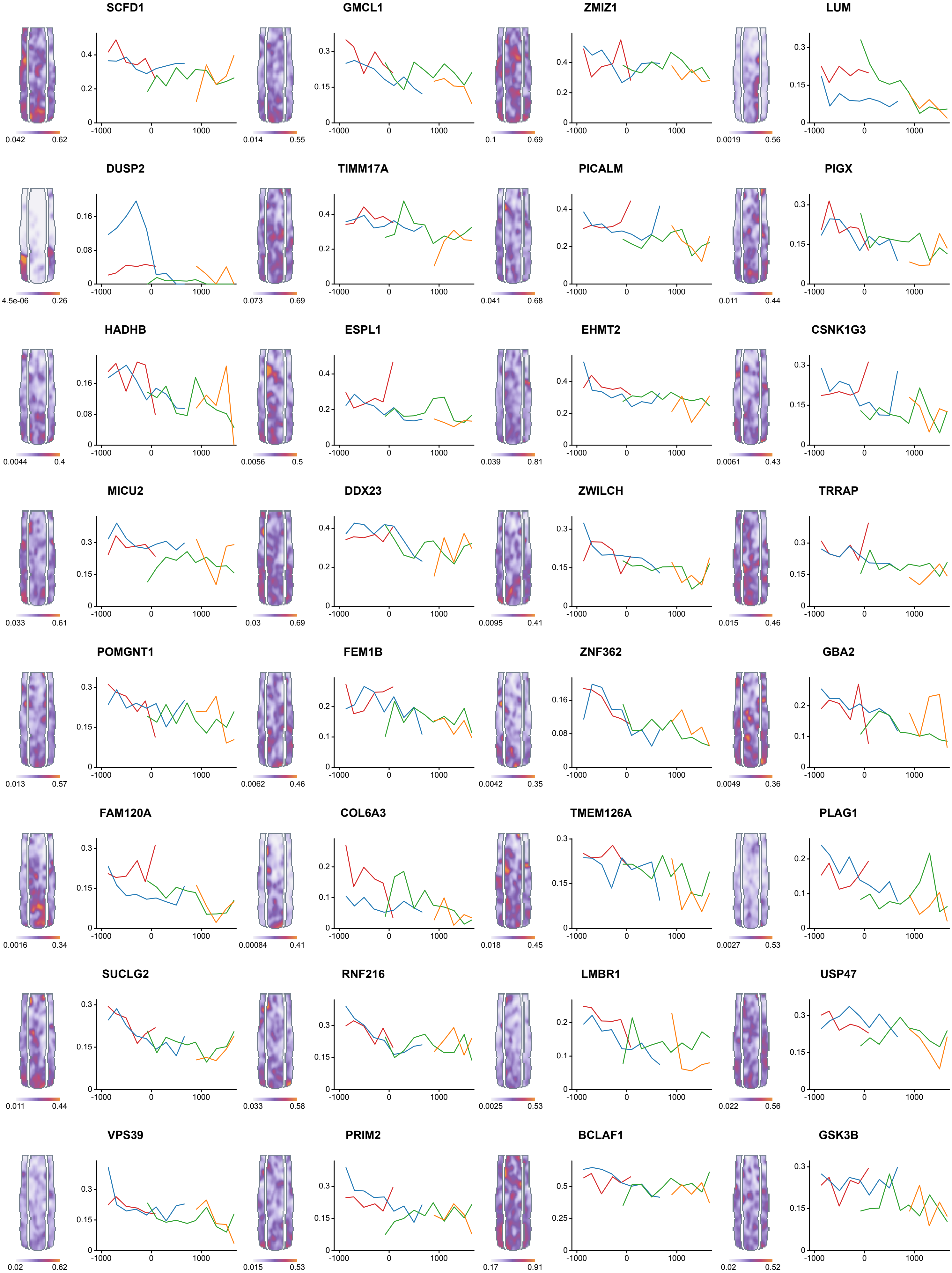

SCFD1
0.4 0.2 0
-1000 0 1000
0.042 0.62
GMCL1
0.3 0.15 0
-1000 0 1000
0.014 0.55
ZMIZ1
0.4 0.2 0
-1000 0 1000
0.1 0.69
LUM
0.3 0.15 0
-1000 0 1000
0.0019 0.56
DUSP2
0.16 0.08 0
-1000 0 1000
4.5e-06 0.26
TIMM17A
0.4 0.2 0
-1000 0 1000
0.073 0.69
PICALM
0.4 0.2 0
-1000 0 1000
0.041 0.68
PIGX
0.3 0.15 0
-1000 0 1000
0.011 0.44
HADHB
0.16 0.08 0
-1000 0 1000
0.0044 0.4
ESPL1
0.4 0.2 0
-1000 0 1000
0.0056 0.5
EHMT2
0.4 0.2 0
-1000 0 1000
0.039 0.81
CSNK1G3
0.3 0.15 0
-1000 0 1000
0.0061 0.43
MICU2
0.3 0.15 0
-1000 0 1000
0.033 0.61
DDX23
0.4 0.2 0
-1000 0 1000
0.03 0.69
ZWILCH
0.3 0.15 0
-1000 0 1000
0.0095 0.41
TRRAP
0.3 0.15 0
-1000 0 1000
0.015 0.46
POMGNT1
0.3 0.15 0
-1000 0 1000
0.013 0.57
FEM1B
0.2 0.1 0
-1000 0 1000
0.0062 0.46
ZNF362
0.16 0.08 0
-1000 0 1000
0.0042 0.35
GBA2
0.2 0.1 0
-1000 0 1000
0.0049 0.36
FAM120A
0.3 0.15 0
-1000 0 1000
0.0016 0.34
COL6A3
0.2 0.1 0
-1000 0 1000
0.00084 0.41
TMEM126A
0.3 0.15 0
-1000 0 1000
0.018 0.45
PLAG1
0.2 0.1 0
-1000 0 1000
0.0027 0.53
SUCLG2
0.3 0.15 0
-1000 0 1000
0.011 0.44
RNF216
0.3 0.15 0
-1000 0 1000
0.033 0.58
LMBR1
0.2 0.1 0
-1000 0 1000
0.0025 0.53
USP47
0.3 0.15 0
-1000 0 1000
0.022 0.56
VPS39
0.3 0.15 0
-1000 0 1000
0.02 0.62
PRIM2
0.3 0.15 0
-1000 0 1000
0.015 0.53
BCLAF1
0.5 0.25 0
-1000 0 1000
0.17 0.91
GSK3B
0.3 0.15 0
-1000 0 1000
0.02 0.52

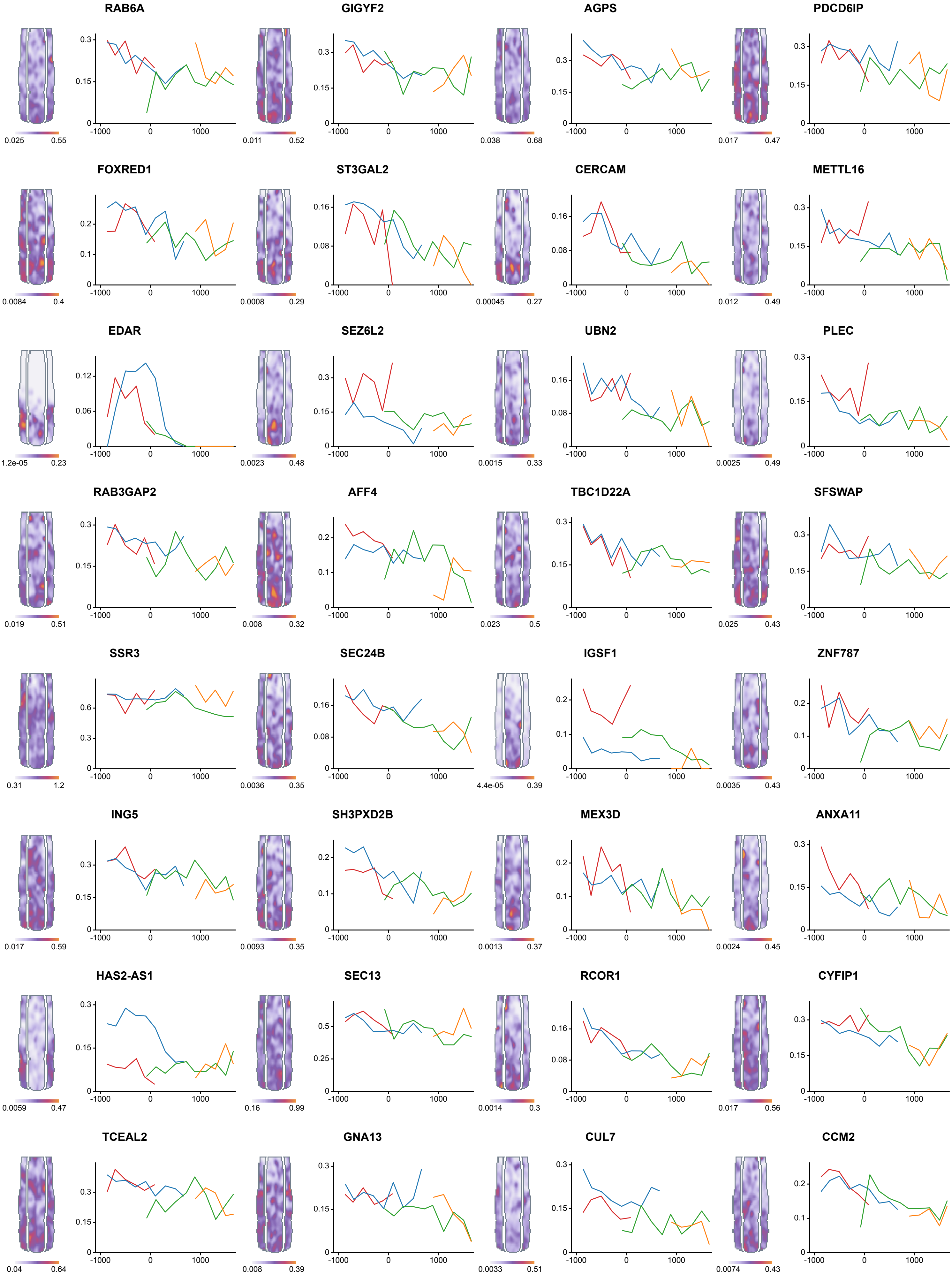

RAB6A
0.3
0.15
0
-1000 0 1000
0.025 0.55
GIGYF2
0.3
0.15
0
-1000 0 1000
0.011 0.52
AGPS
0.3
0.15
0
-1000 0 1000
0.038 0.68
PDCD6IP
0.3
0.15
0
-1000 0 1000
0.017 0.47
FOXRED1
0.2
0.1
0
-1000 0 1000
0.0084 0.4
ST3GAL2
0.16
0.08
0
-1000 0 1000
0.0008 0.29
CERCAM
0.16
0.08
0
-1000 0 1000
0.00045 0.27
METTL16
0.3
0.15
0
-1000 0 1000
0.012 0.49
EDAR
0.12
0.06
0
-1000 0 1000
1.2e-05 0.23
SEZ6L2
0.3
0.15
0
-1000 0 1000
0.0023 0.48
UBN2
0.16
0.08
0
-1000 0 1000
0.0015 0.33
PLEC
0.3
0.15
0
-1000 0 1000
0.0025 0.49
RAB3GAP2
0.3
0.15
0
-1000 0 1000
0.019 0.51
AFF4
0.2
0.1
0
-1000 0 1000
0.008 0.32
TBC1D22A
0.3
0.15
0
-1000 0 1000
0.023 0.5
SFSWAP
0.3
0.15
0
-1000 0 1000
0.025 0.43
SSR3
0.6
0.3
0
-1000 0 1000
0.31 1.2
SEC24B
0.16
0.08
0
-1000 0 1000
0.0036 0.35
IGSF1
0.2
0.1
0
-1000 0 1000
4.4e-05 0.39
ZNF787
0.2
0.1
0
-1000 0 1000
0.0035 0.43
ING5
0.3
0.15
0
-1000 0 1000
0.017 0.59
SH3PXD2B
0.2
0.1
0
-1000 0 1000
0.0093 0.35
MEX3D
0.2
0.1
0
-1000 0 1000
0.0013 0.37
ANXA11
0.3
0.15
0
-1000 0 1000
0.0024 0.45
HAS2-AS1
0.3
0.15
0
-1000 0 1000
0.0059 0.47
SEC13
0.5
0.25
0
-1000 0 1000
0.16 0.99
RCOR1
0.16
0.08
0
-1000 0 1000
0.0014 0.3
CYFIP1
0.3
0.15
0
-1000 0 1000
0.017 0.56
TCEAL2
0.3
0.15
0
-1000 0 1000
0.04 0.64
GNA13
0.3
0.15
0
-1000 0 1000
0.008 0.39
CUL7
0.3
0.15
0
-1000 0 1000
0.0033 0.51
CCM2
0.2
0.1
0
-1000 0 1000
0.0074 0.43

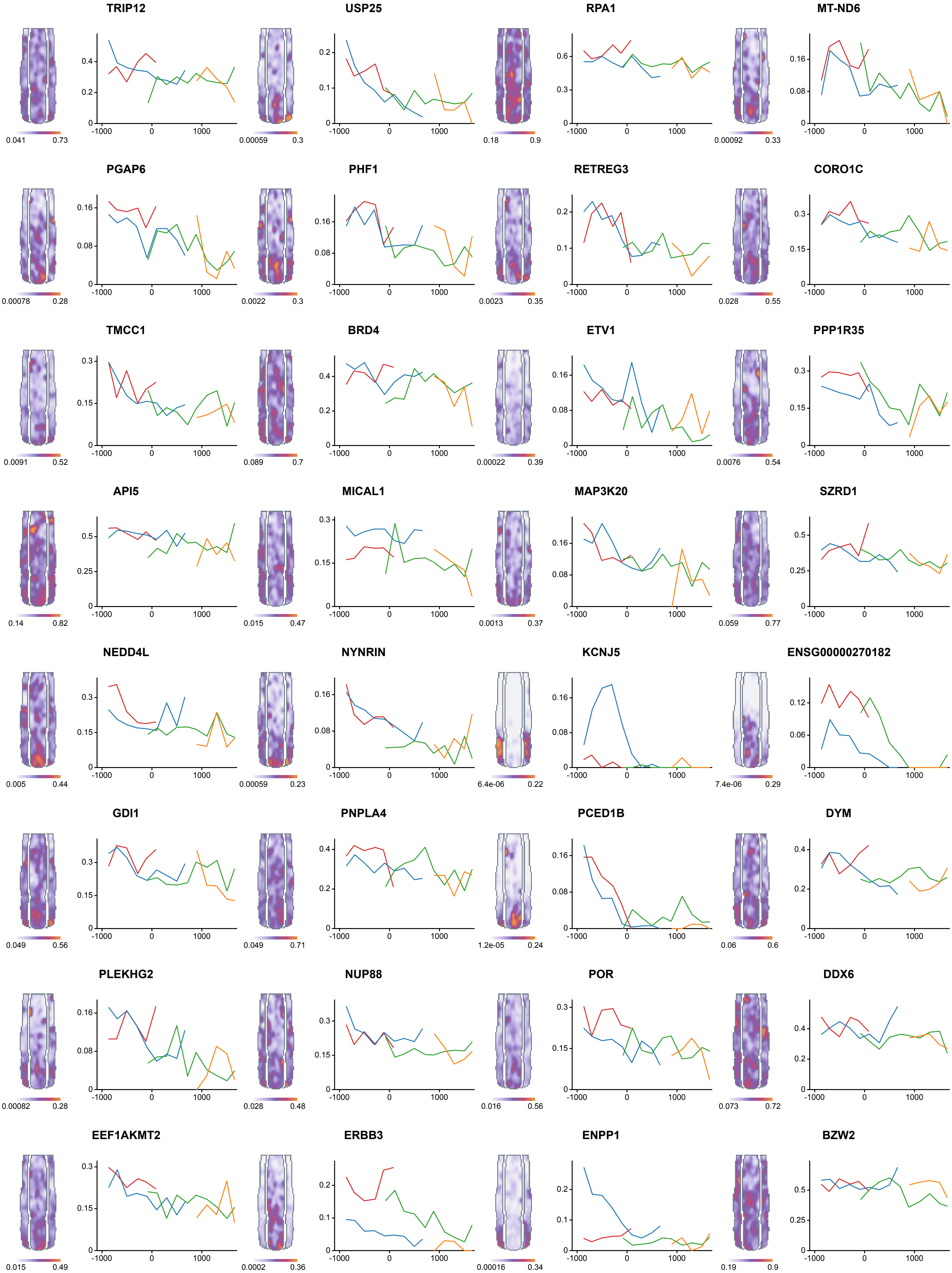

TRIP12
0.4
0.2
0
-1000 0 1000
0.041 0.73
USP25
0.2
0.1
0
-1000 0 1000
0.00059 0.3
RPA1
0.6
0.3
0
-1000 0 1000
0.18 0.9
MT-ND6
0.16
0.08
0
-1000 0 1000
0.00092 0.33
PGAP6
0.16
0.08
0
-1000 0 1000
0.00078 0.28
PHF1
0.16
0.08
0
-1000 0 1000
0.0022 0.3
RETREG3
0.2
0.1
0
-1000 0 1000
0.0023 0.35
CORO1C
0.3
0.15
0
-1000 0 1000
0.028 0.55
TMCC1
0.3
0.15
0
-1000 0 1000
0.0091 0.52
BRD4
0.4
0.2
0
-1000 0 1000
0.089 0.7
ETV1
0.16
0.08
0
-1000 0 1000
0.00022 0.39
PPP1R35
0.3
0.15
0
-1000 0 1000
0.0076 0.54
API5
0.5
0.25
0
-1000 0 1000
0.14 0.82
MICAL1
0.3
0.15
0
-1000 0 1000
0.015 0.47
MAP3K20
0.16
0.08
0
-1000 0 1000
0.0013 0.37
SZRD1
0.5
0.25
0
-1000 0 1000
0.059 0.77
NEDD4L
0.3
0.15
0
-1000 0 1000
0.005 0.44
NYNRIN
0.16
0.08
0
-1000 0 1000
0.00059 0.23
KCNJ5
0.16
0.08
0
-1000 0 1000
6.4e-06 0.22
ENSG00000270182
0.12
0.06
0
-1000 0 1000
7.4e-06 0.29
GDI1
0.3
0.15
0
-1000 0 1000
0.049 0.56
PNPLA4
0.4
0.2
0
-1000 0 1000
0.049 0.71
PCED1B
0.16
0.08
0
-1000 0 1000
1.2e-05 0.24
DYM
0.4
0.2
0
-1000 0 1000
0.06 0.6
PLEKHG2
0.16
0.08
0
-1000 0 1000
0.00082 0.28
NUP88
0.3
0.15
0
-1000 0 1000
0.028 0.48
POR
0.3
0.15
0
-1000 0 1000
0.016 0.56
DDX6
0.4
0.2
0
-1000 0 1000
0.073 0.72
EEF1AKMT2
0.3
0.15
0
-1000 0 1000
0.015 0.49
ERBB3
0.2
0.1
0
-1000 0 1000
0.0002 0.36
ENPP1
0.2
0.1
0
-1000 0 1000
0.00016 0.34
BZW2
0.5
0.25
0
-1000 0 1000
0.19 0.9

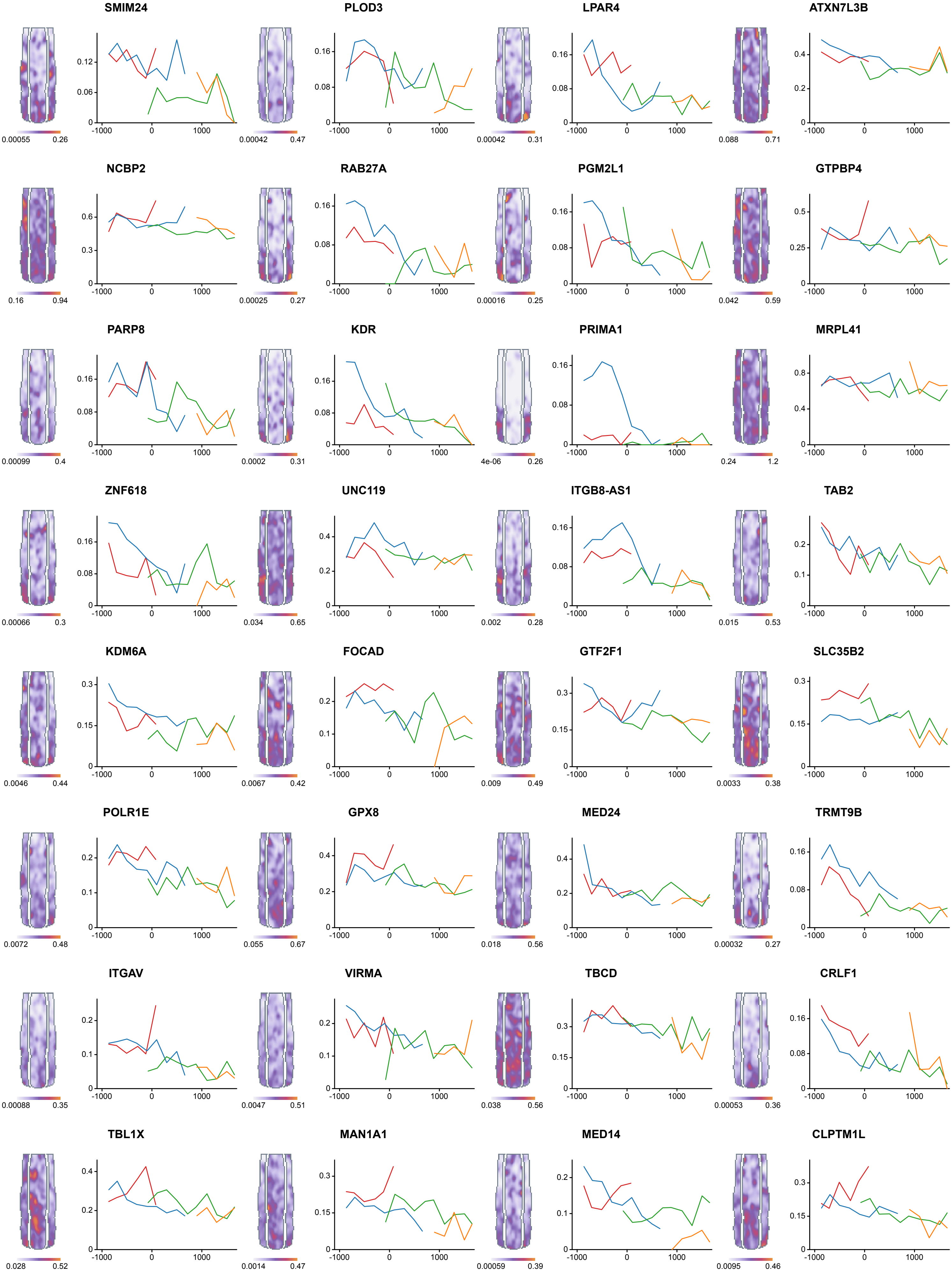

SMIM24
0.12 0.06 0
-1000 0 1000
0.00055 0.26
PLOD3
0.16 0.08 0
-1000 0 1000
0.00042 0.47
LPAR4
0.16 0.08 0
-1000 0 1000
0.00042 0.31
ATXN7L3B
0.4 0.2 0
-1000 0 1000
0.088 0.71
NCBP2
0.6 0.3 0
-1000 0 1000
0.16 0.94
RAB27A
0.16 0.08 0
-1000 0 1000
0.00025 0.27
PGM2L1
0.16 0.08 0
-1000 0 1000
0.00016 0.25
GTPBP4
0.5 0.25 0
-1000 0 1000
0.042 0.59
PARP8
0.16 0.08 0
-1000 0 1000
0.00099 0.4
KDR
0.16 0.08 0
-1000 0 1000
0.0002 0.31
PRIMA1
0.16 0.08 0
-1000 0 1000
4e-06 0.26
MRPL41
0.8 0.4 0
-1000 0 1000
0.24 1.2
ZNF618
0.16 0.08 0
-1000 0 1000
0.00066 0.3
UNC119
0.4 0.2 0
-1000 0 1000
0.034 0.65
ITGB8-AS1
0.16 0.08 0
-1000 0 1000
0.002 0.28
TAB2
0.2 0.1 0
-1000 0 1000
0.015 0.53
KDM6A
0.3 0.15 0
-1000 0 1000
0.0046 0.44
FOCAD
0.2 0.1 0
-1000 0 1000
0.0067 0.42
GTF2F1
0.3 0.15 0
-1000 0 1000
0.009 0.49
SLC35B2
0.3 0.15 0
-1000 0 1000
0.0033 0.38
POLR1E
0.2 0.1 0
-1000 0 1000
0.0072 0.48
GPX8
0.4 0.2 0
-1000 0 1000
0.055 0.67
MED24
0.4 0.2 0
-1000 0 1000
0.018 0.56
TRMT9B
0.16 0.08 0
-1000 0 1000
0.00032 0.27
ITGAV
0.2 0.1 0
-1000 0 1000
0.00088 0.35
VIRMA
0.2 0.1 0
-1000 0 1000
0.0047 0.51
TBCD
0.3 0.15 0
-1000 0 1000
0.038 0.56
CRLF1
0.16 0.08 0
-1000 0 1000
0.00053 0.36
TBL1X
0.4 0.2 0
-1000 0 1000
0.028 0.52
MAN1A1
0.3 0.15 0
-1000 0 1000
0.0014 0.47
MED14
0.2 0.1 0
-1000 0 1000
0.00059 0.39
CLPTM1L
0.3 0.15 0
-1000 0 1000
0.0095 0.46

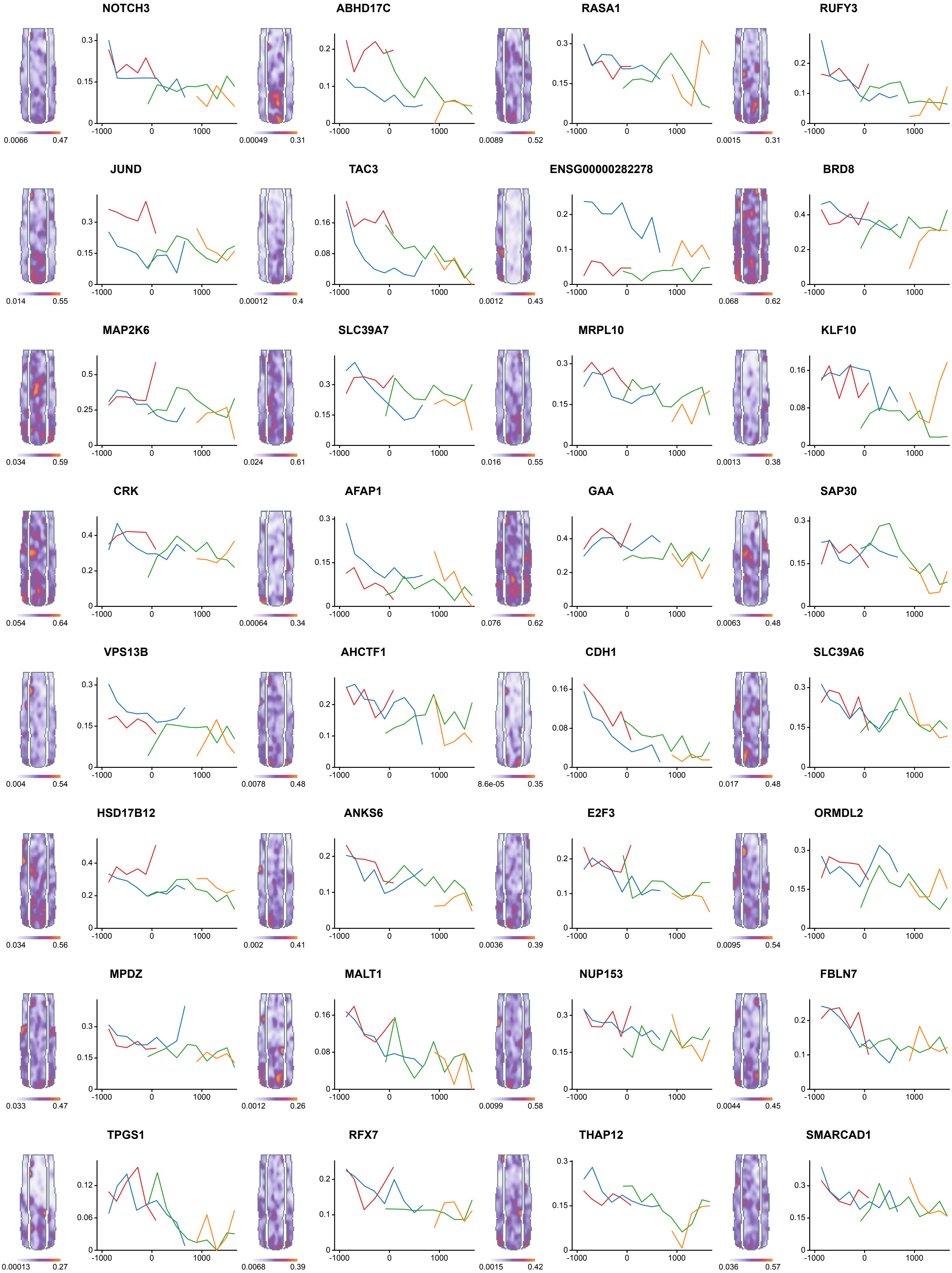

NOTCH3
0.3 0.15 0
-1000 0 1000
0.0066 0.47
ABHD17C
0.2 0.1 0
-1000 0 1000
0.00049 0.31
RASA1
0.3 0.15 0
-1000 0 1000
0.0089 0.52
RUFY3
0.2 0.1 0
-1000 0 1000
0.0015 0.31
JUND
0.3 0.15 0
-1000 0 1000
0.014 0.55
TAC3
0.16 0.08 0
-1000 0 1000
0.00012 0.4
ENSG00000282278
0.2 0.1 0
-1000 0 1000
0.0012 0.43
BRD8
0.4 0.2 0
-1000 0 1000
0.068 0.62
MAP2K6
0.5 0.25 0
-1000 0 1000
0.034 0.59
SLC39A7
0.3 0.15 0
-1000 0 1000
0.024 0.61
MRPL10
0.3 0.15 0
-1000 0 1000
0.016 0.55
KLF10
0.16 0.08 0
-1000 0 1000
0.0013 0.38
CRK
0.4 0.2 0
-1000 0 1000
0.054 0.64
AFAP1
0.3 0.15 0
-1000 0 1000
0.00064 0.34
GAA
0.4 0.2 0
-1000 0 1000
0.076 0.62
SAP30
0.3 0.15 0
-1000 0 1000
0.0063 0.48
VPS13B
0.3 0.15 0
-1000 0 1000
0.004 0.54
AHCTF1
0.2 0.1 0
-1000 0 1000
0.0078 0.48
CDH1
0.16 0.08 0
-1000 0 1000
8.6e-05 0.35
SLC39A6
0.3 0.15 0
-1000 0 1000
0.017 0.48
HSD17B12
0.4 0.2 0
-1000 0 1000
0.034 0.56
ANKS6
0.2 0.1 0
-1000 0 1000
0.002 0.41
E2F3
0.2 0.1 0
-1000 0 1000
0.0036 0.39
ORMDL2
0.3 0.15 0
-1000 0 1000
0.0095 0.54
MPDZ
0.3 0.15 0
-1000 0 1000
0.033 0.47
MALT1
0.16 0.08 0
-1000 0 1000
0.0012 0.26
NUP153
0.3 0.15 0
-1000 0 1000
0.0099 0.58
FBLN7
0.2 0.1 0
-1000 0 1000
0.0044 0.45
TPGS1
0.12 0.06 0
-1000 0 1000
0.00013 0.27
RFX7
0.2 0.1 0
-1000 0 1000
0.0068 0.39
THAP12
0.3 0.15 0
-1000 0 1000
0.0015 0.42
SMARCAD1
0.3 0.15 0
-1000 0 1000
0.036 0.57

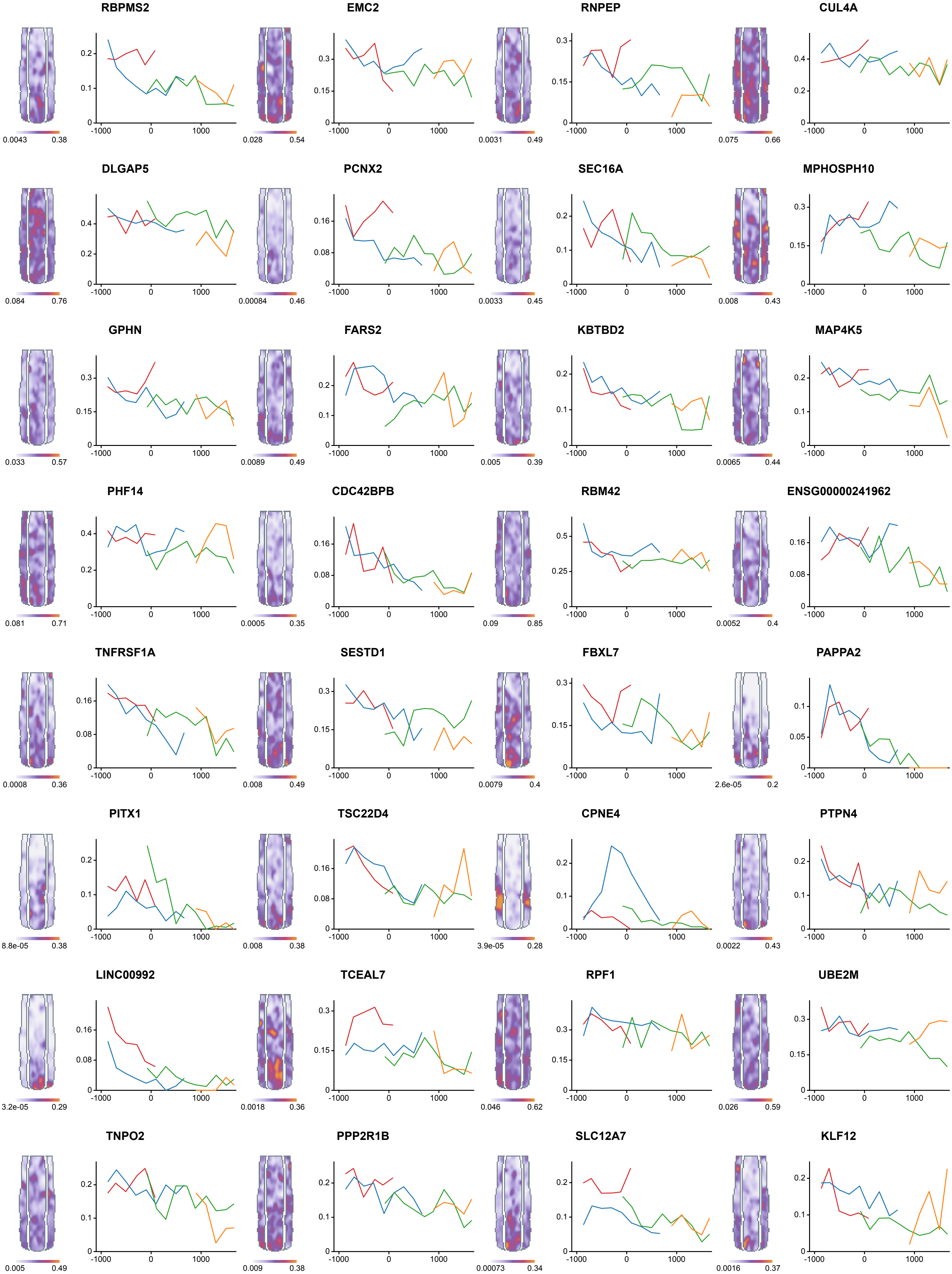

RBPMS2
0.2 0.1 0
-1000 0 1000
0.0043 0.38
EMC2
0.3 0.15 0
-1000 0 1000
0.028 0.54
RNPEP
0.3 0.15 0
-1000 0 1000
0.0031 0.49
CUL4A
0.4 0.2 0
-1000 0 1000
0.075 0.66
DLGAP5
0.4 0.2 0
-1000 0 1000
0.084 0.76
PCNX2
0.16 0.08 0
-1000 0 1000
0.00084 0.46
SEC16A
0.2 0.1 0
-1000 0 1000
0.0033 0.45
MPHOSPH10
0.3 0.15 0
-1000 0 1000
0.008 0.43
GPHN
0.3 0.15 0
-1000 0 1000
0.033 0.57
FARS2
0.2 0.1 0
-1000 0 1000
0.0089 0.49
KBTBD2
0.2 0.1 0
-1000 0 1000
0.005 0.39
MAP4K5
0.2 0.1 0
-1000 0 1000
0.0065 0.44
PHF14
0.4 0.2 0
-1000 0 1000
0.081 0.71
CDC42BPB
0.16 0.08 0
-1000 0 1000
0.0005 0.35
RBM42
0.5 0.25 0
-1000 0 1000
0.09 0.85
ENSG00000241962
0.16 0.08 0
-1000 0 1000
0.0052 0.4
TNFRSF1A
0.16 0.08 0
-1000 0 1000
0.0008 0.36
SESTD1
0.3 0.15 0
-1000 0 1000
0.008 0.49
FBXL7
0.3 0.15 0
-1000 0 1000
0.0079 0.4
PAPPA2
0.1 0.05 0
-1000 0 1000
2.6e-05 0.2
PITX1
0.2 0.1 0
-1000 0 1000
8.8e-05 0.38
TSC22D4
0.16 0.08 0
-1000 0 1000
0.008 0.38
CPNE4
0.2 0.1 0
-1000 0 1000
3.9e-05 0.28
PTPN4
0.2 0.1 0
-1000 0 1000
0.0022 0.43
LINC00992
0.16 0.08 0
-1000 0 1000
3.2e-05 0.29
TCEAL7
0.3 0.15 0
-1000 0 1000
0.0018 0.36
RPF1
0.3 0.15 0
-1000 0 1000
0.046 0.62
UBE2M
0.3 0.15 0
-1000 0 1000
0.026 0.59
TNPO2
0.2 0.1 0
-1000 0 1000
0.005 0.49
PPP2R1B
0.2 0.1 0
-1000 0 1000
0.009 0.38
SLC12A7
0.2 0.1 0
-1000 0 1000
0.00073 0.34
KLF12
0.2 0.1 0
-1000 0 1000
0.0016 0.37

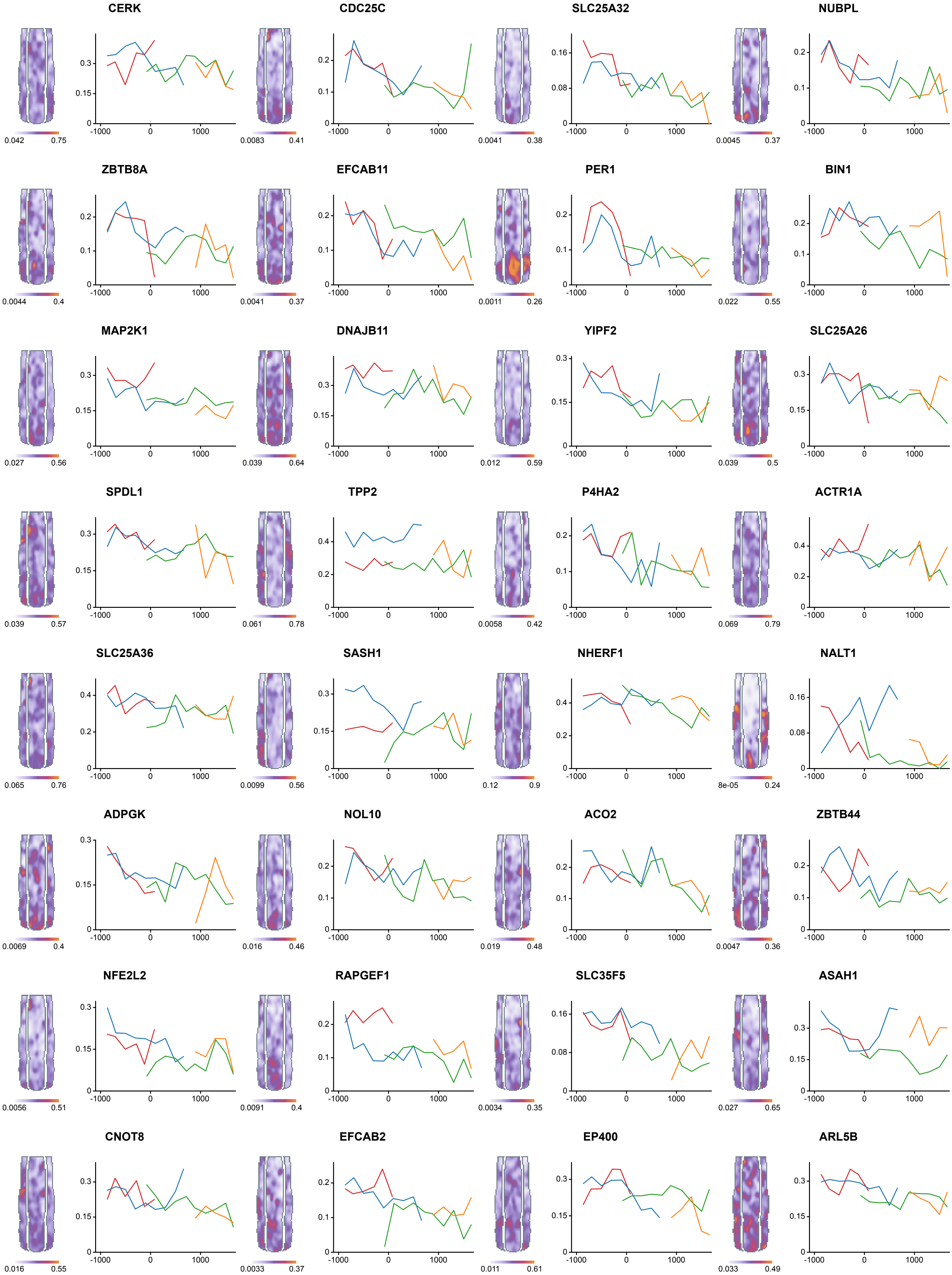

CERK
0.3
0.15
0
-1000 0 1000
0.042 0.75
CDC25C
0.2
0.1
0
-1000 0 1000
0.0083 0.41
SLC25A32
0.16
0.08
0
-1000 0 1000
0.0041 0.38
NUBPL
0.2
0.1
0
-1000 0 1000
0.0045 0.37
ZBTB8A
0.2
0.1
0
-1000 0 1000
0.0044 0.4
EFCAB11
0.2
0.1
0
-1000 0 1000
0.0041 0.37
PER1
0.2
0.1
0
-1000 0 1000
0.0011 0.26
BIN1
0.2
0.1
0
-1000 0 1000
0.022 0.55
MAP2K1
0.3
0.15
0
-1000 0 1000
0.027 0.56
DNAJB11
0.3
0.15
0
-1000 0 1000
0.039 0.64
YIPF2
0.3
0.15
0
-1000 0 1000
0.012 0.59
SLC25A26
0.3
0.15
0
-1000 0 1000
0.039 0.5
SPDL1
0.3
0.15
0
-1000 0 1000
0.039 0.57
TPP2
0.4
0.2
0
-1000 0 1000
0.061 0.78
P4HA2
0.2
0.1
0
-1000 0 1000
0.0058 0.42
ACTR1A
0.4
0.2
0
-1000 0 1000
0.069 0.79
SLC25A36
0.4
0.2
0
-1000 0 1000
0.065 0.76
SASH1
0.3
0.15
0
-1000 0 1000
0.0099 0.56
NHERF1
0.4
0.2
0
-1000 0 1000
0.12 0.9
NALT1
0.16
0.08
0
-1000 0 1000
8e-05 0.24
ADPGK
0.3
0.15
0
-1000 0 1000
0.0069 0.4
NOL10
0.2
0.1
0
-1000 0 1000
0.016 0.46
ACO2
0.2
0.1
0
-1000 0 1000
0.019 0.48
ZBTB44
0.2
0.1
0
-1000 0 1000
0.0047 0.36
NFE2L2
0.3
0.15
0
-1000 0 1000
0.0056 0.51
RAPGEF1
0.2
0.1
0
-1000 0 1000
0.0091 0.4
SLC35F5
0.16
0.08
0
-1000 0 1000
0.0034 0.35
ASAH1
0.3
0.15
0
-1000 0 1000
0.027 0.65
CNOT8
0.3
0.15
0
-1000 0 1000
0.016 0.55
EFCAB2
0.2
0.1
0
-1000 0 1000
0.0033 0.37
EP400
0.3
0.15
0
-1000 0 1000
0.011 0.61
ARL5B
0.3
0.15
0
-1000 0 1000
0.033 0.49

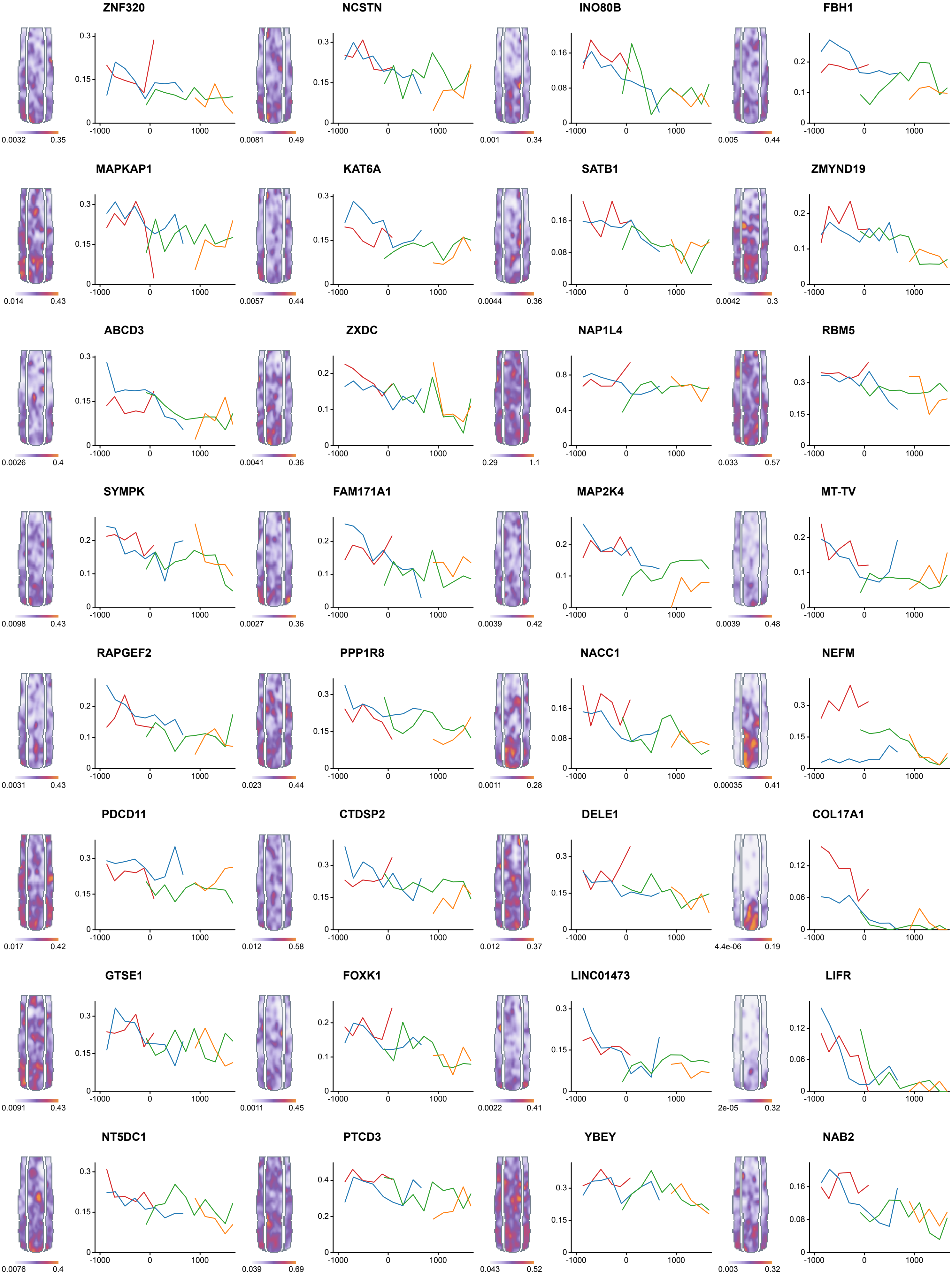

ZNF320
0.3 0.15 0
-1000 0 1000
0.0032 0.35
NCSTN
0.3 0.15 0
-1000 0 1000
0.0081 0.49
INO80B
0.16 0.08 0
-1000 0 1000
0.001 0.34
FBH1
0.2 0.1 0
-1000 0 1000
0.005 0.44
MAPKAP1
0.3 0.15 0
-1000 0 1000
0.014 0.43
KAT6A
0.3 0.15 0
-1000 0 1000
0.0057 0.44
SATB1
0.16 0.08 0
-1000 0 1000
0.0044 0.36
ZMYND19
0.2 0.1 0
-1000 0 1000
0.0042 0.3
ABCD3
0.3 0.15 0
-1000 0 1000
0.0026 0.4
ZXDC
0.2 0.1 0
-1000 0 1000
0.0041 0.36
NAP1L4
0.8 0.4 0
-1000 0 1000
0.29 1.1
RBM5
0.3 0.15 0
-1000 0 1000
0.033 0.57
SYMPK
0.2 0.1 0
-1000 0 1000
0.0098 0.43
FAM171A1
0.2 0.1 0
-1000 0 1000
0.0027 0.36
MAP2K4
0.2 0.1 0
-1000 0 1000
0.0039 0.42
MT-TV
0.2 0.1 0
-1000 0 1000
0.0039 0.48
RAPGEF2
0.2 0.1 0
-1000 0 1000
0.0031 0.43
PPP1R8
0.3 0.15 0
-1000 0 1000
0.023 0.44
NACC1
0.16 0.08 0
-1000 0 1000
0.0011 0.28
NEFM
0.3 0.15 0
-1000 0 1000
0.00035 0.41
PDCD11
0.3 0.15 0
-1000 0 1000
0.017 0.42
CTDSP2
0.3 0.15 0
-1000 0 1000
0.012 0.58
DELE1
0.3 0.15 0
-1000 0 1000
0.012 0.37
COL17A1
0.12 0.06 0
-1000 0 1000
4.4e-06 0.19
GTSE1
0.3 0.15 0
-1000 0 1000
0.0091 0.43
FOXK1
0.2 0.1 0
-1000 0 1000
0.0011 0.45
LINC01473
0.3 0.15 0
-1000 0 1000
0.0022 0.41
LIFR
0.12 0.06 0
-1000 0 1000
2e-05 0.32
NT5DC1
0.3 0.15 0
-1000 0 1000
0.0076 0.4
PTCD3
0.4 0.2 0
-1000 0 1000
0.039 0.69
YBEY
0.3 0.15 0
-1000 0 1000
0.043 0.52
NAB2
0.16 0.08 0
-1000 0 1000
0.003 0.32

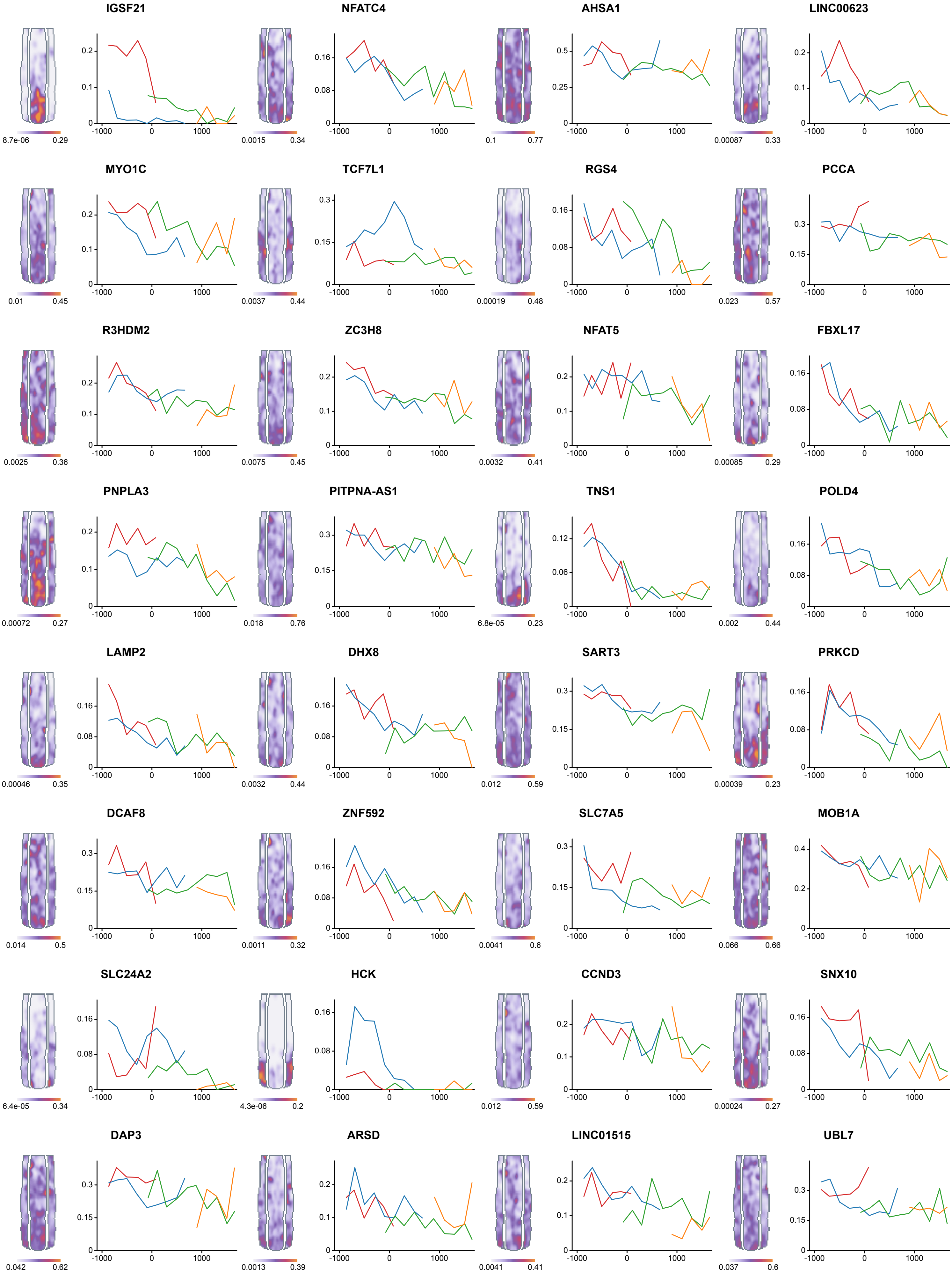

IGSF21
0.2 0.1 0
-1000 0 1000
8.7e-06 0.29
NFATC4
0.16 0.08 0
-1000 0 1000
0.0015 0.34
AHSA1
0.5 0.25 0
-1000 0 1000
0.1 0.77
LINC00623
0.2 0.1 0
-1000 0 1000
0.00087 0.33
MYO1C
0.2 0.1 0
-1000 0 1000
0.01 0.45
TCF7L1
0.3 0.15 0
-1000 0 1000
0.0037 0.44
RGS4
0.16 0.08 0
-1000 0 1000
0.00019 0.48
PCCA
0.3 0.15 0
-1000 0 1000
0.023 0.57
R3HDM2
0.2 0.1 0
-1000 0 1000
0.0025 0.36
ZC3H8
0.2 0.1 0
-1000 0 1000
0.0075 0.45
NFAT5
0.2 0.1 0
-1000 0 1000
0.0032 0.41
FBXL17
0.16 0.08 0
-1000 0 1000
0.00085 0.29
PNPLA3
0.2 0.1 0
-1000 0 1000
0.00072 0.27
PITPNA-AS1
0.3 0.15 0
-1000 0 1000
0.018 0.76
TNS1
0.12 0.06 0
-1000 0 1000
6.8e-05 0.23
POLD4
0.16 0.08 0
-1000 0 1000
0.002 0.44
LAMP2
0.16 0.08 0
-1000 0 1000
0.00046 0.35
DHX8
0.16 0.08 0
-1000 0 1000
0.0032 0.44
SART3
0.3 0.15 0
-1000 0 1000
0.012 0.59
PRKCD
0.16 0.08 0
-1000 0 1000
0.00039 0.23
DCAF8
0.3 0.15 0
-1000 0 1000
0.014 0.5
ZNF592
0.16 0.08 0
-1000 0 1000
0.0011 0.32
SLC7A5
0.3 0.15 0
-1000 0 1000
0.0041 0.6
MOB1A
0.4 0.2 0
-1000 0 1000
0.066 0.66
SLC24A2
0.16 0.08 0
-1000 0 1000
6.4e-05 0.34
HCK
0.16 0.08 0
-1000 0 1000
4.3e-06 0.2
CCND3
0.2 0.1 0
-1000 0 1000
0.012 0.59
SNX10
0.16 0.08 0
-1000 0 1000
0.00024 0.27
DAP3
0.3 0.15 0
-1000 0 1000
0.042 0.62
ARSD
0.2 0.1 0
-1000 0 1000
0.0013 0.39
LINC01515
0.2 0.1 0
-1000 0 1000
0.0041 0.41
UBL7
0.3 0.15 0
-1000 0 1000
0.037 0.6

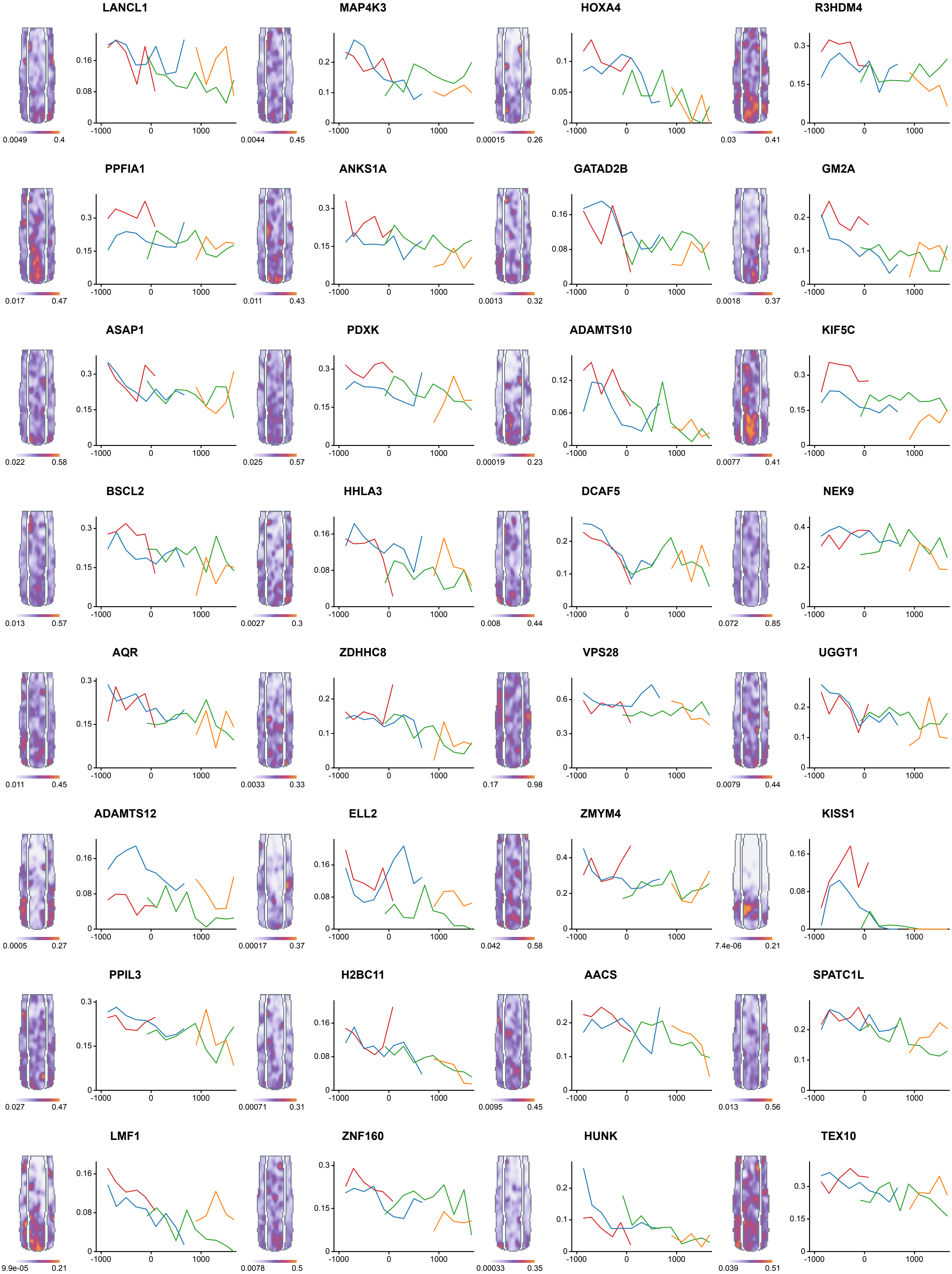

LANCL1
0.16
0.08
0
-1000 0 1000
0.0049 0.4
MAP4K3
0.2
0.1
0
-1000 0 1000
0.0044 0.45
HOXA4
0.1
0.05
0
-1000 0 1000
0.00015 0.26
R3HDM4
0.3
0.15
0
-1000 0 1000
0.03 0.41
PPFIA1
0.3
0.15
0
-1000 0 1000
0.017 0.47
ANKS1A
0.3
0.15
0
-1000 0 1000
0.011 0.43
GATAD2B
0.16
0.08
0
-1000 0 1000
0.0013 0.32
GM2A
0.2
0.1
0
-1000 0 1000
0.0018 0.37
ASAP1
0.3
0.15
0
-1000 0 1000
0.022 0.58
PDXK
0.3
0.15
0
-1000 0 1000
0.025 0.57
ADAMTS10
0.12
0.06
0
-1000 0 1000
0.00019 0.23
KIF5C
0.3
0.15
0
-1000 0 1000
0.0077 0.41
BSCL2
0.3
0.15
0
-1000 0 1000
0.013 0.57
HHLA3
0.16
0.08
0
-1000 0 1000
0.0027 0.3
DCAF5
0.2
0.1
0
-1000 0 1000
0.008 0.44
NEK9
0.4
0.2
0
-1000 0 1000
0.072 0.85
AQR
0.3
0.15
0
-1000 0 1000
0.011 0.45
ZDHHC8
0.2
0.1
0
-1000 0 1000
0.0033 0.33
VPS28
0.6
0.3
0
-1000 0 1000
0.17 0.98
UGGT1
0.2
0.1
0
-1000 0 1000
0.0079 0.44
ADAMTS12
0.16
0.08
0
-1000 0 1000
0.0005 0.27
ELL2
0.16
0.08
0
-1000 0 1000
0.00017 0.37
ZMYM4
0.4
0.2
0
-1000 0 1000
0.042 0.58
KISS1
0.16
0.08
0
-1000 0 1000
7.4e-06 0.21
PPIL3
0.3
0.15
0
-1000 0 1000
0.027 0.47
H2BC11
0.16
0.08
0
-1000 0 1000
0.00071 0.31
AACS
0.2
0.1
0
-1000 0 1000
0.0095 0.45
SPATC1L
0.2
0.1
0
-1000 0 1000
0.013 0.56
LMF1
0.16
0.08
0
-1000 0 1000
9.9e-05 0.21
ZNF160
0.3
0.15
0
-1000 0 1000
0.0078 0.5
HUNK
0.2
0.1
0
-1000 0 1000
0.00033 0.35
TEX10
0.3
0.15
0
-1000 0 1000
0.039 0.51

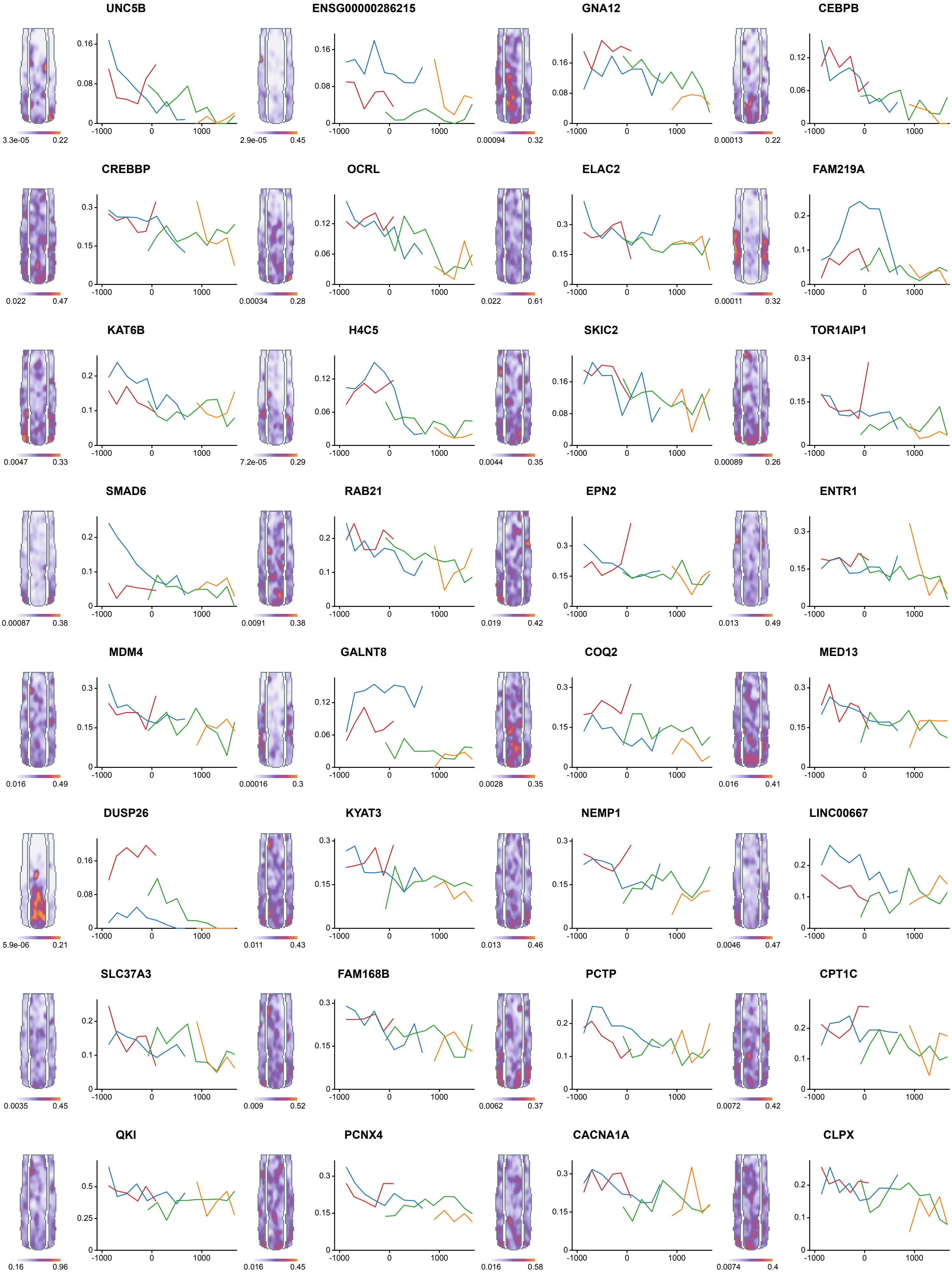

UNC5B
0.16 0.08 0
-1000 0 1000
3.3e-05 0.22

ENSG00000286215
0.16 0.08 0
-1000 0 1000
2.9e-05 0.45

GNA12
0.16 0.08 0
-1000 0 1000
0.00094 0.32

CEBPB
0.12 0.06 0
-1000 0 1000
0.00013 0.22

CREBBP
0.3 0.15 0
-1000 0 1000
0.022 0.47

OCRL
0.12 0.06 0
-1000 0 1000
0.00034 0.28

ELAC2
0.3 0.15 0
-1000 0 1000
0.022 0.61

FAM219A
0.2 0.1 0
-1000 0 1000
0.00011 0.32

KAT6B
0.2 0.1 0
-1000 0 1000
0.0047 0.33

H4C5
0.12 0.06 0
-1000 0 1000
7.2e-05 0.29

SKIC2
0.16 0.08 0
-1000 0 1000
0.0044 0.35

TOR1AIP1
0.3 0.15 0
-1000 0 1000
0.00089 0.26

SMAD6
0.2 0.1 0
-1000 0 1000
0.00087 0.38

RAB21
0.2 0.1 0
-1000 0 1000
0.0091 0.38

EPN2
0.3 0.15 0
-1000 0 1000
0.019 0.42

ENTR1
0.3 0.15 0
-1000 0 1000
0.013 0.49

MDM4
0.3 0.15 0
-1000 0 1000
0.016 0.49

GALNT8
0.12 0.06 0
-1000 0 1000
0.00016 0.3

COQ2
0.3 0.15 0
-1000 0 1000
0.0028 0.35

MED13
0.3 0.15 0
-1000 0 1000
0.016 0.41

DUSP26
0.16 0.08 0
-1000 0 1000
5.9e-06 0.21

KYAT3
0.3 0.15 0
-1000 0 1000
0.011 0.43

NEMP1
0.3 0.15 0
-1000 0 1000
0.013 0.46

LINC00667
0.2 0.1 0
-1000 0 1000
0.0046 0.47

SLC37A3
0.2 0.1 0
-1000 0 1000
0.0035 0.45

FAM168B
0.3 0.15 0
-1000 0 1000
0.009 0.52

PCTP
0.2 0.1 0
-1000 0 1000
0.0062 0.37

CPT1C
0.2 0.1 0
-1000 0 1000
0.0072 0.42

QKI
0.5 0.25 0
-1000 0 1000
0.16 0.96

PCNX4
0.3 0.15 0
-1000 0 1000
0.016 0.45

CACNA1A
0.3 0.15 0
-1000 0 1000
0.016 0.58

CLPX
0.2 0.1 0
-1000 0 1000
0.0074 0.4

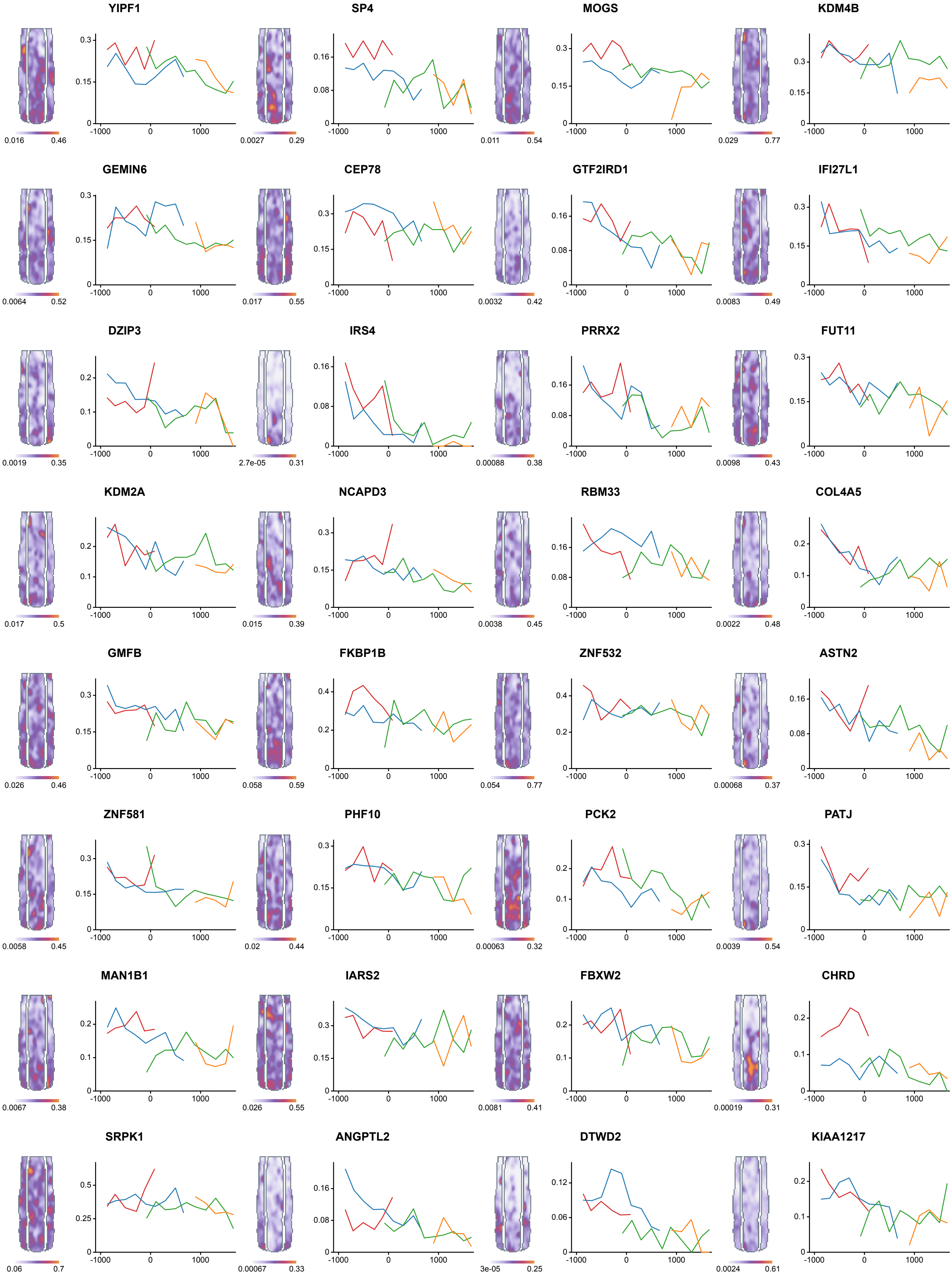


YIPF1
0.3 0.15 0
-1000 0 1000
0.016 0.46
SP4
0.16 0.08 0
-1000 0 1000
0.0027 0.29
MOGS
0.3 0.15 0
-1000 0 1000
0.011 0.54
KDM4B
0.3 0.15 0
-1000 0 1000
0.029 0.77
GEMIN6
0.3 0.15 0
-1000 0 1000
0.0064 0.52
CEP78
0.3 0.15 0
-1000 0 1000
0.017 0.55
GTF2IRD1
0.16 0.08 0
-1000 0 1000
0.0032 0.42
IFI27L1
0.3 0.15 0
-1000 0 1000
0.0083 0.49
DZIP3
0.2 0.1 0
-1000 0 1000
0.0019 0.35
IRS4
0.16 0.08 0
-1000 0 1000
2.7e-05 0.31
PRRX2
0.16 0.08 0
-1000 0 1000
0.00088 0.38
FUT11
0.3 0.15 0
-1000 0 1000
0.0098 0.43
KDM2A
0.2 0.1 0
-1000 0 1000
0.017 0.5
NCAPD3
0.3 0.15 0
-1000 0 1000
0.015 0.39
RBM33
0.16 0.08 0
-1000 0 1000
0.0038 0.45
COL4A5
0.2 0.1 0
-1000 0 1000
0.0022 0.48
GMFB
0.3 0.15 0
-1000 0 1000
0.026 0.46
FKBP1B
0.4 0.2 0
-1000 0 1000
0.058 0.59
ZNF532
0.4 0.2 0
-1000 0 1000
0.054 0.77
ASTN2
0.16 0.08 0
-1000 0 1000
0.00068 0.37
ZNF581
0.3 0.15 0
-1000 0 1000
0.0058 0.45
PHF10
0.3 0.15 0
-1000 0 1000
0.02 0.44
PCK2
0.2 0.1 0
-1000 0 1000
0.00063 0.32
PATJ
0.3 0.15 0
-1000 0 1000
0.0039 0.54
MAN1B1
0.2 0.1 0
-1000 0 1000
0.0067 0.38
IARS2
0.3 0.15 0
-1000 0 1000
0.026 0.55
FBXW2
0.2 0.1 0
-1000 0 1000
0.0081 0.41
CHRD
0.2 0.1 0
-1000 0 1000
0.00019 0.31
SRPK1
0.5 0.25 0
-1000 0 1000
0.06 0.7
ANGPTL2
0.16 0.08 0
-1000 0 1000
0.00067 0.33
DTWD2
0.12 0.06 0
-1000 0 1000
3e-05 0.25
KIAA1217
0.2 0.1 0
-1000 0 1000
0.0024 0.61

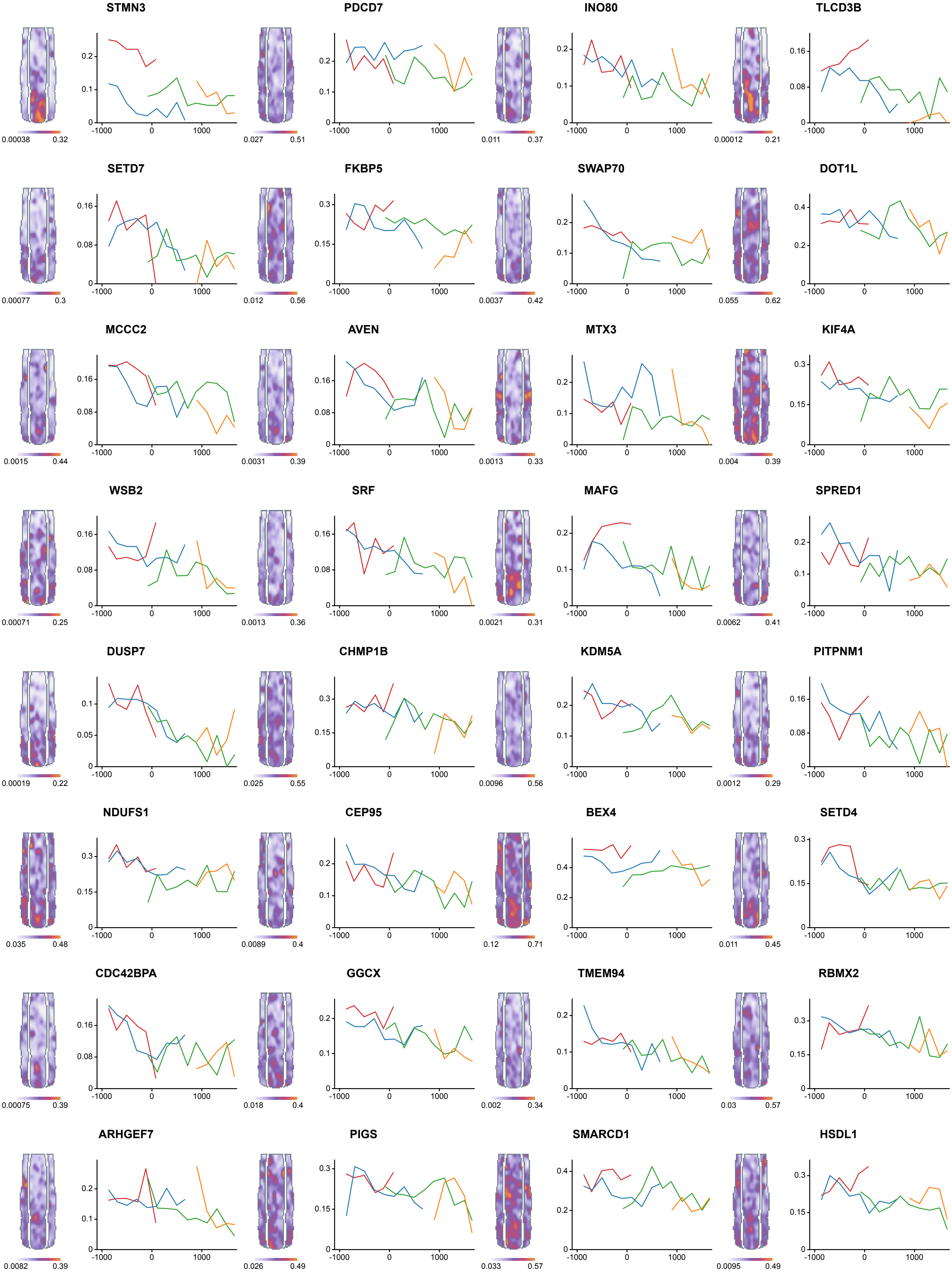


STMN3
0.2 0.1 0
-1000 0 1000
0.00038 0.32
PDCD7
0.2 0.1 0
-1000 0 1000
0.027 0.51
INO80
0.2 0.1 0
-1000 0 1000
0.011 0.37
TLCD3B
0.16 0.08 0
-1000 0 1000
0.00012 0.21
SETD7
0.16 0.08 0
-1000 0 1000
0.00077 0.3
FKBP5
0.3 0.15 0
-1000 0 1000
0.012 0.56
SWAP70
0.2 0.1 0
-1000 0 1000
0.0037 0.42
DOT1L
0.4 0.2 0
-1000 0 1000
0.055 0.62
MCCC2
0.16 0.08 0
-1000 0 1000
0.0015 0.44
AVEN
0.16 0.08 0
-1000 0 1000
0.0031 0.39
MTX3
0.2 0.1 0
-1000 0 1000
0.0013 0.33
KIF4A
0.3 0.15 0
-1000 0 1000
0.004 0.39
WSB2
0.16 0.08 0
-1000 0 1000
0.00071 0.25
SRF
0.16 0.08 0
-1000 0 1000
0.0013 0.36
MAFG
0.2 0.1 0
-1000 0 1000
0.0021 0.31
SPRED1
0.2 0.1 0
-1000 0 1000
0.0062 0.41
DUSP7
0.1 0.05 0
-1000 0 1000
0.00019 0.22
CHMP1B
0.3 0.15 0
-1000 0 1000
0.025 0.55
KDM5A
0.2 0.1 0
-1000 0 1000
0.0096 0.56
PITPNM1
0.16 0.08 0
-1000 0 1000
0.0012 0.29
NDUFS1
0.3 0.15 0
-1000 0 1000
0.035 0.48
CEP95
0.2 0.1 0
-1000 0 1000
0.0089 0.4
BEX4
0.4 0.2 0.2 0
-1000 0 1000
0.12 0.71
SETD4
0.3 0.15 0
-1000 0 1000
0.011 0.45
CDC42BPA
0.16 0.08 0
-1000 0 1000
0.00075 0.39
GGCX
0.2 0.1 0
-1000 0 1000
0.018 0.4
TMEM94
0.2 0.1 0
-1000 0 1000
0.002 0.34
RBMX2
0.3 0.15 0
-1000 0 1000
0.03 0.57
ARHGEF7
0.2 0.1 0
-1000 0 1000
0.0082 0.39
PIGS
0.3 0.15 0
-1000 0 1000
0.026 0.49
SMARCD1
0.4 0.2 0
-1000 0 1000
0.033 0.57
HSDL1
0.3 0.15 0
-1000 0 1000
0.0095 0.49

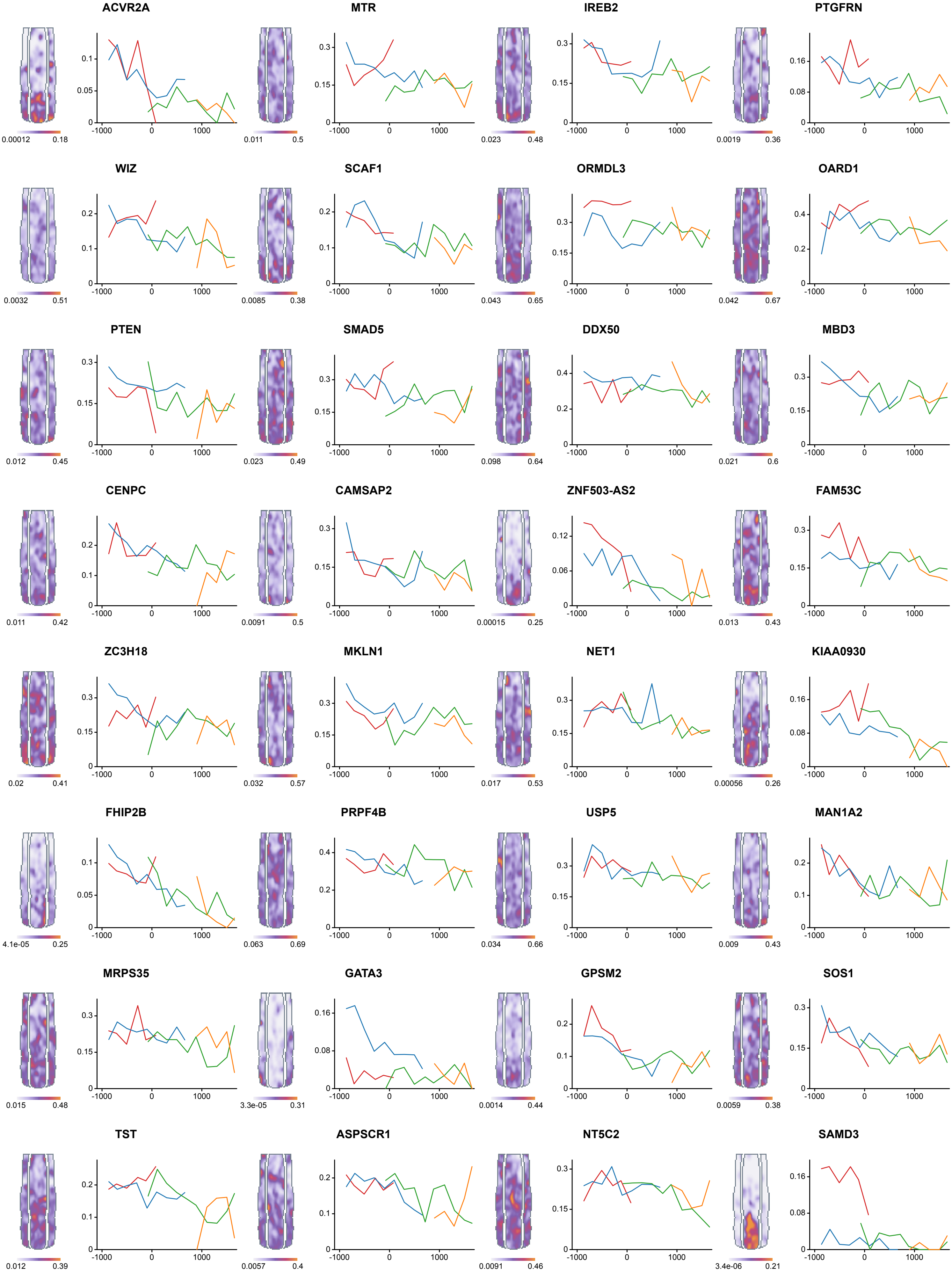

ACVR2A
0.1
0.05
0
-1000 0 1000
0.00012 0.18
MTR
0.3
0.15
0
-1000 0 1000
0.011 0.5
IREB2
0.3
0.15
0
-1000 0 1000
0.023 0.48
PTGFRN
0.16
0.08
0
-1000 0 1000
0.0019 0.36
WIZ
0.2
0.1
0
-1000 0 1000
0.0032 0.51
SCAF1
0.2
0.1
0
-1000 0 1000
0.0085 0.38
ORMDL3
0.3
0.15
0
-1000 0 1000
0.043 0.65
OARD1
0.4
0.2
0
-1000 0 1000
0.042 0.67
PTEN
0.3
0.15
0
-1000 0 1000
0.012 0.45
SMAD5
0.3
0.15
0
-1000 0 1000
0.023 0.49
DDX50
0.4
0.2
0
-1000 0 1000
0.098 0.64
MBD3
0.3
0.15
0
-1000 0 1000
0.021 0.6
CENPC
0.2
0.1
0
-1000 0 1000
0.011 0.42
CAMSAP2
0.3
0.15
0
-1000 0 1000
0.0091 0.5
ZNF503-AS2
0.12
0.06
0
-1000 0 1000
0.00015 0.25
FAM53C
0.3
0.15
0
-1000 0 1000
0.013 0.43
ZC3H18
0.3
0.15
0
-1000 0 1000
0.02 0.41
MKLN1
0.3
0.15
0
-1000 0 1000
0.032 0.57
NET1
0.3
0.15
0
-1000 0 1000
0.017 0.53
KIAA0930
0.16
0.08
0
-1000 0 1000
0.00056 0.26
FHIP2B
0.1
0.05
0
-1000 0 1000
4.1e-05 0.25
PRPF4B
0.4
0.2
0
-1000 0 1000
0.063 0.69
USP5
0.3
0.15
0
-1000 0 1000
0.034 0.66
MAN1A2
0.2
0.1
0
-1000 0 1000
0.009 0.43
MRPS35
0.3
0.15
0
-1000 0 1000
0.015 0.48
GATA3
0.16
0.08
0
-1000 0 1000
3.3e-05 0.31
GPSM2
0.2
0.1
0
-1000 0 1000
0.0014 0.44
SOS1
0.3
0.15
0
-1000 0 1000
0.0059 0.38
TST
0.2
0.1
0
-1000 0 1000
0.012 0.39
ASPSCR1
0.2
0.1
0
-1000 0 1000
0.0057 0.4
NT5C2
0.3
0.15
0
-1000 0 1000
0.0091 0.46
SAMD3
0.16
0.08
0
-1000 0 1000
3.4e-06 0.21

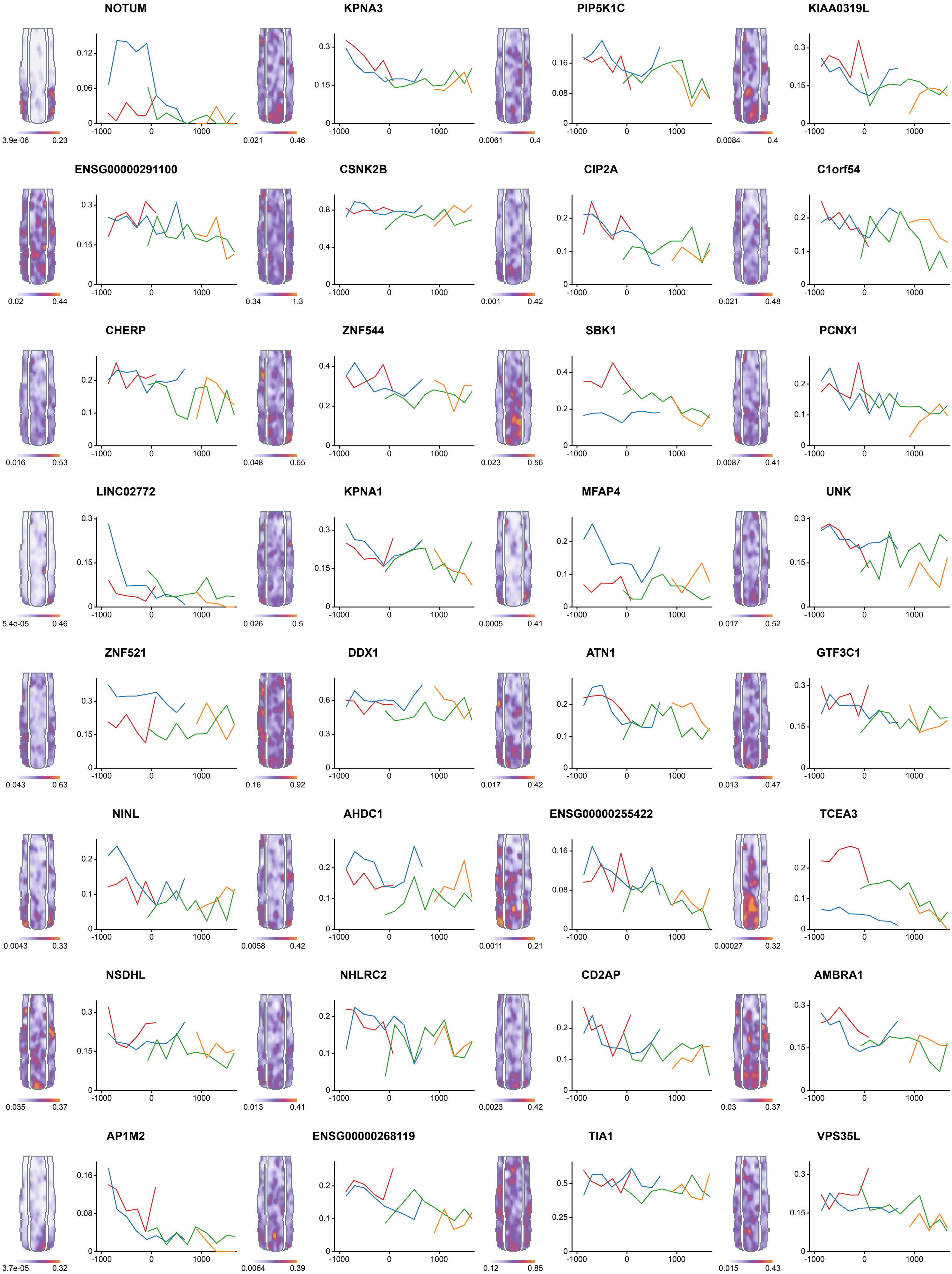

NOTUM
0.12 0.06 0
-1000 0 1000
3.9e-06 0.23
KPNA3
0.3 0.15 0
-1000 0 1000
0.021 0.46
PIP5K1C
0.16 0.08 0
-1000 0 1000
0.0061 0.4
KIAA0319L
0.3 0.15 0
-1000 0 1000
0.0084 0.4
ENSG00000291100
0.3 0.15 0
-1000 0 1000
0.02 0.44
CSNK2B
0.8 0.4 0
-1000 0 1000
0.34 1.3
CIP2A
0.2 0.1 0
-1000 0 1000
0.001 0.42
C1orf54
0.2 0.1 0
-1000 0 1000
0.021 0.48
CHERP
0.2 0.1 0
-1000 0 1000
0.016 0.53
ZNF544
0.4 0.2 0
-1000 0 1000
0.048 0.65
SBK1
0.4 0.2 0
-1000 0 1000
0.023 0.56
PCNX1
0.2 0.1 0
-1000 0 1000
0.0087 0.41
LINC02772
0.3 0.15 0
-1000 0 1000
5.4e-05 0.46
KPNA1
0.3 0.15 0
-1000 0 1000
0.026 0.5
MFAP4
0.2 0.1 0
-1000 0 1000
0.0005 0.41
UNK
0.3 0.15 0
-1000 0 1000
0.017 0.52
ZNF521
0.3 0.15 0
-1000 0 1000
0.043 0.63
DDX1
0.6 0.3 0
-1000 0 1000
0.16 0.92
ATN1
0.2 0.1 0
-1000 0 1000
0.017 0.42
GTF3C1
0.3 0.15 0
-1000 0 1000
0.013 0.47
NINL
0.2 0.1 0
-1000 0 1000
0.0043 0.33
AHDC1
0.2 0.1 0
-1000 0 1000
0.0058 0.42
ENSG00000255422
0.16 0.08 0
-1000 0 1000
0.0011 0.21
TCEA3
0.2 0.1 0
-1000 0 1000
0.00027 0.32
NSDHL
0.3 0.15 0
-1000 0 1000
0.035 0.37
NHLRC2
0.2 0.1 0
-1000 0 1000
0.013 0.41
CD2AP
0.2 0.1 0
-1000 0 1000
0.0023 0.42
AMBRA1
0.3 0.15 0
-1000 0 1000
0.03 0.37
AP1M2
0.16 0.08 0
-1000 0 1000
3.7e-05 0.32
ENSG00000268119
0.2 0.1 0
-1000 0 1000
0.0064 0.39
TIA1
0.5 0.25 0
-1000 0 1000
0.12 0.85
VPS35L
0.3 0.15 0
-1000 0 1000
0.015 0.43

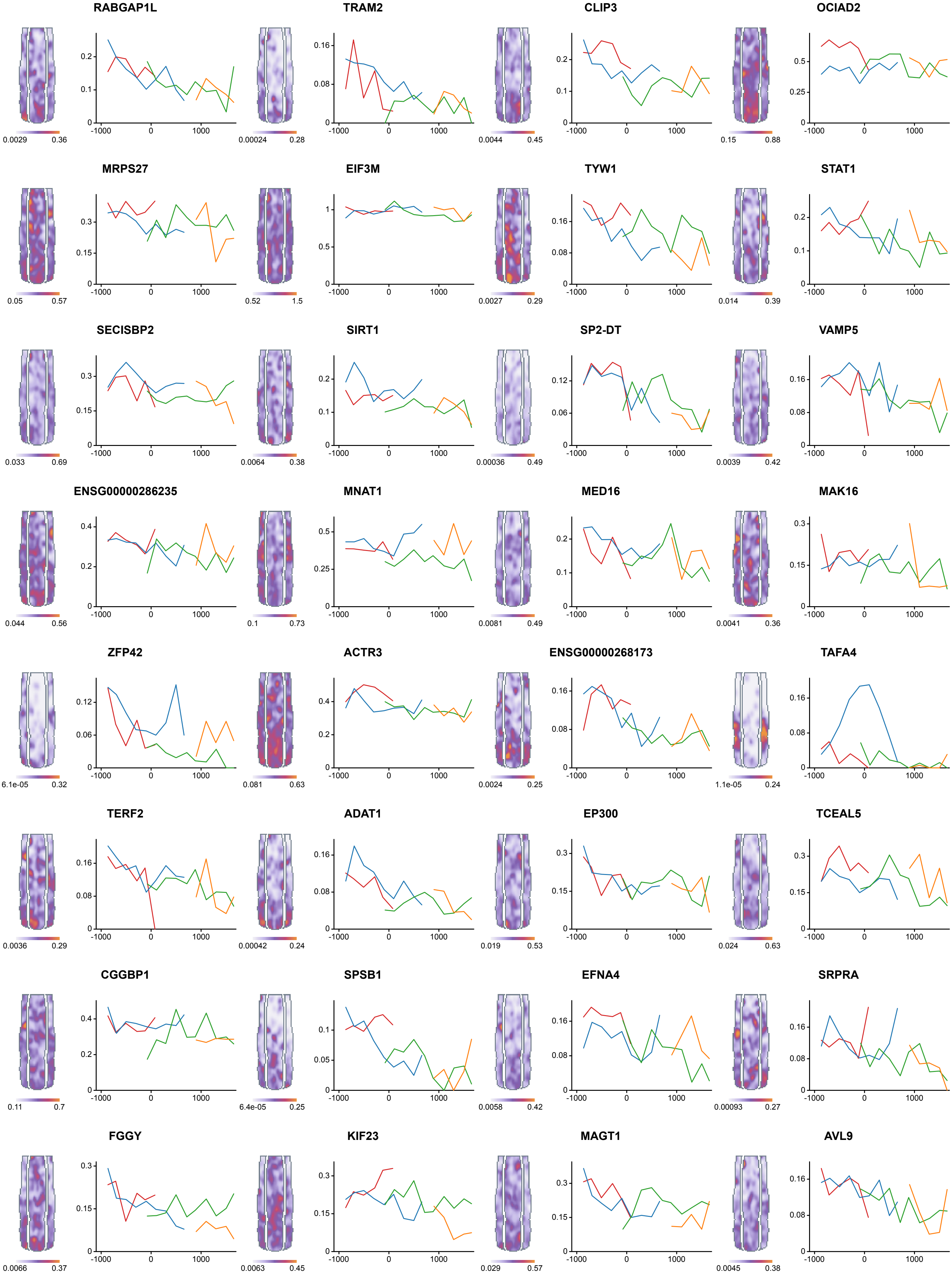

RABGAP1L
0.2 0.1 0
-1000 0 1000
0.0029 0.36
TRAM2
0.16 0.08 0
-1000 0 1000
0.00024 0.28
CLIP3
0.2 0.1 0
-1000 0 1000
0.0044 0.45
OCIAD2
0.5 0.25 0
-1000 0 1000
0.15 0.88
MRPS27
0.3 0.15 0
-1000 0 1000
0.05 0.57
EIF3M
1 0.5 0
-1000 0 1000
0.52 1.5
TYW1
0.16 0.08 0
-1000 0 1000
0.0027 0.29
STAT1
0.2 0.1 0
-1000 0 1000
0.014 0.39
SECISBP2
0.3 0.15 0
-1000 0 1000
0.033 0.69
SIRT1
0.2 0.1 0
-1000 0 1000
0.0064 0.38
SP2-DT
0.12 0.06 0
-1000 0 1000
0.00036 0.49
VAMP5
0.16 0.08 0
-1000 0 1000
0.0039 0.42
ENSG00000286235
0.4 0.2 0
-1000 0 1000
0.044 0.56
MNAT1
0.5 0.25 0
-1000 0 1000
0.1 0.73
MED16
0.2 0.1 0
-1000 0 1000
0.0081 0.49
MAK16
0.3 0.15 0
-1000 0 1000
0.0041 0.36
ZFP42
0.12 0.06 0
-1000 0 1000
6.1e-05 0.32
ACTR3
0.4 0.2 0
-1000 0 1000
0.081 0.63
ENSG00000268173
0.16 0.08 0
-1000 0 1000
0.0024 0.25
TAFA4
0.16 0.08 0
-1000 0 1000
1.1e-05 0.24
TERF2
0.16 0.08 0
-1000 0 1000
0.0036 0.29
ADAT1
0.16 0.08 0
-1000 0 1000
0.00042 0.24
EP300
0.3 0.15 0
-1000 0 1000
0.019 0.53
TCEAL5
0.3 0.15 0
-1000 0 1000
0.024 0.63
CGGBP1
0.4 0.2 0
-1000 0 1000
0.11 0.7
SPSB1
0.1 0.05 0
-1000 0 1000
6.4e-05 0.25
EFNA4
0.16 0.08 0
-1000 0 1000
0.0058 0.42
SRPRA
0.16 0.08 0
-1000 0 1000
0.00093 0.27
FGGY
0.3 0.15 0
-1000 0 1000
0.0066 0.37
KIF23
0.3 0.15 0
-1000 0 1000
0.0063 0.45
MAGT1
0.3 0.15 0
-1000 0 1000
0.029 0.57
AVL9
0.16 0.08 0
-1000 0 1000
0.0045 0.38

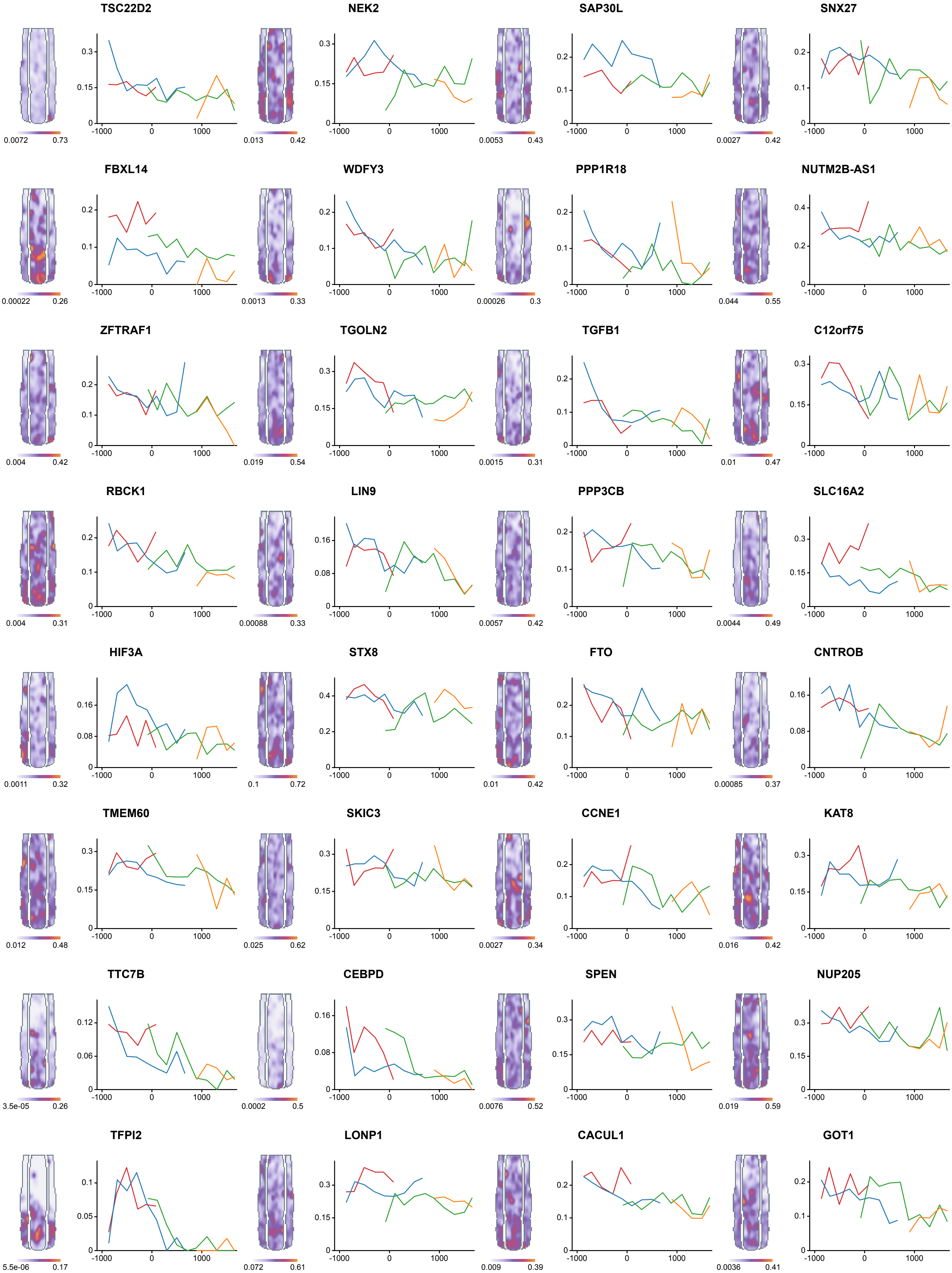

TSC22D2
0.3 0.15 0
-1000 0 1000
0.0072 0.73
NEK2
0.3 0.15 0
-1000 0 1000
0.013 0.42
SAP30L
0.2 0.1 0
-1000 0 1000
0.0053 0.43
SNX27
0.2 0.1 0
-1000 0 1000
0.0027 0.42
FBXL14
0.2 0.1 0
-1000 0 1000
0.00022 0.26
WDFY3
0.2 0.1 0
-1000 0 1000
0.0013 0.33
PPP1R18
0.2 0.1 0
-1000 0 1000
0.00026 0.3
NUTM2B-AS1
0.4 0.2 0
-1000 0 1000
0.044 0.55
ZFTRAF1
0.2 0.1 0
-1000 0 1000
0.004 0.42
TGOLN2
0.3 0.15 0
-1000 0 1000
0.019 0.54
TGFB1
0.2 0.1 0
-1000 0 1000
0.0015 0.31
C12orf75
0.3 0.15 0
-1000 0 1000
0.01 0.47
RBCK1
0.2 0.1 0
-1000 0 1000
0.004 0.31
LIN9
0.16 0.08 0
-1000 0 1000
0.00088 0.33
PPP3CB
0.2 0.1 0
-1000 0 1000
0.0057 0.42
SLC16A2
0.3 0.15 0
-1000 0 1000
0.0044 0.49
HIF3A
0.16 0.08 0
-1000 0 1000
0.0011 0.32
STX8
0.4 0.2 0
-1000 0 1000
0.1 0.72
FTO
0.2 0.1 0
-1000 0 1000
0.01 0.42
CNTROB
0.16 0.08 0
-1000 0 1000
0.00085 0.37
TMEM60
0.3 0.15 0
-1000 0 1000
0.012 0.48
SKIC3
0.3 0.15 0
-1000 0 1000
0.025 0.62
CCNE1
0.2 0.1 0
-1000 0 1000
0.0027 0.34
KAT8
0.3 0.15 0
-1000 0 1000
0.016 0.42
TTC7B
0.12 0.06 0
-1000 0 1000
3.5e-05 0.26
CEBPD
0.16 0.08 0
-1000 0 1000
0.0002 0.5
SPEN
0.3 0.15 0
-1000 0 1000
0.0076 0.52
NUP205
0.3 0.15 0
-1000 0 1000
0.019 0.59
TFPI2
0.1 0.05 0
-1000 0 1000
5.5e-06 0.17
LONP1
0.3 0.15 0
-1000 0 1000
0.072 0.61
CACUL1
0.2 0.1 0
-1000 0 1000
0.009 0.39
GOT1
0.2 0.1 0
-1000 0 1000
0.0036 0.41

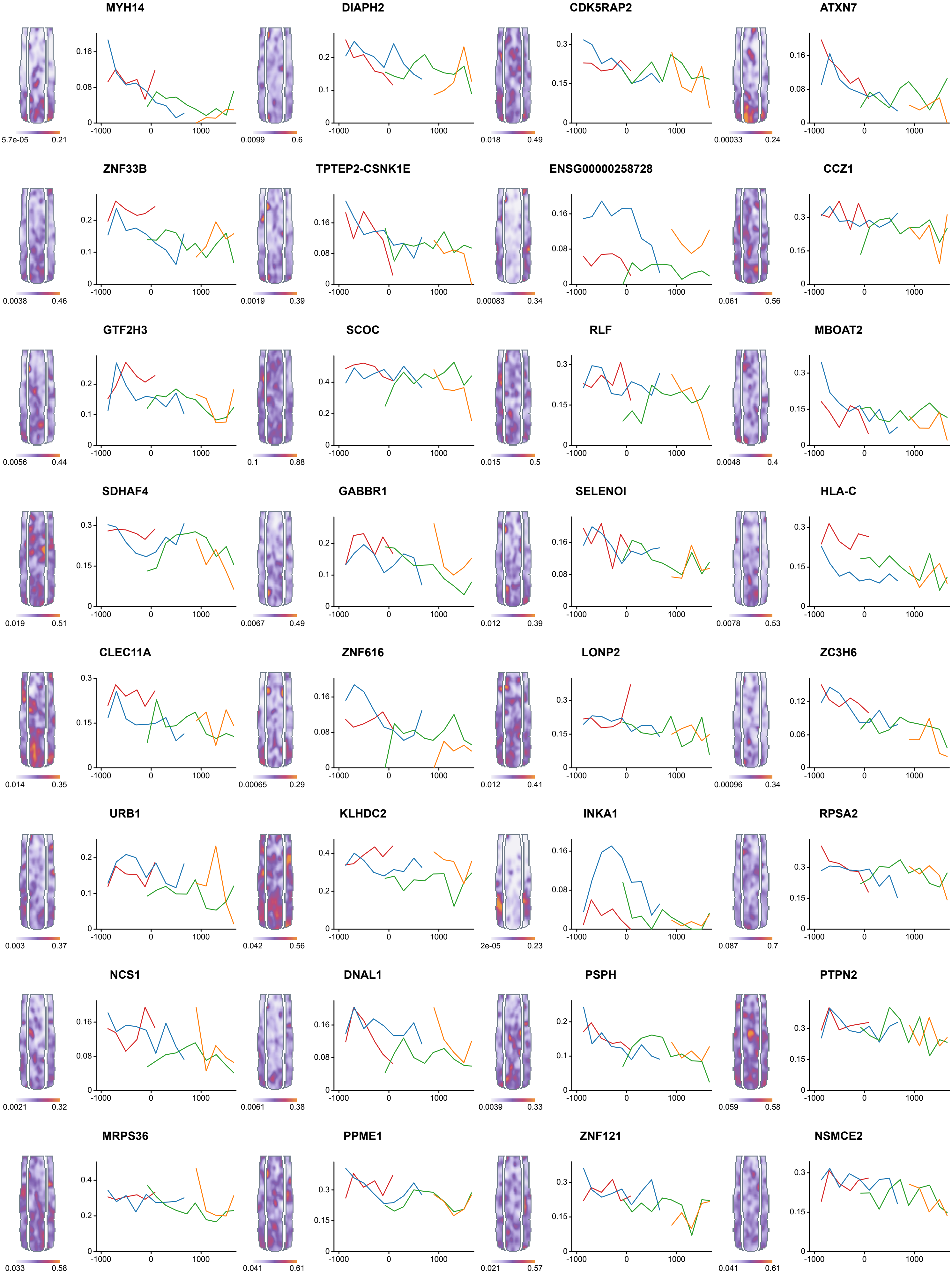

MYH14
0.16
0.08
0
-1000 0 1000
5.7e-05 0.21
DIAPH2
0.2
0.1
0
-1000 0 1000
0.0099 0.6
CDK5RAP2
0.3
0.15
0
-1000 0 1000
0.018 0.49
ATXN7
0.16
0.08
0
-1000 0 1000
0.00033 0.24
ZNF33B
0.2
0.1
0
-1000 0 1000
0.0038 0.46
TPTEP2-CSNK1E
0.16
0.08
0
-1000 0 1000
0.0019 0.39
ENSG00000258728
0.16
0.08
0
-1000 0 1000
0.00083 0.34
CCZ1
0.3
0.15
0
-1000 0 1000
0.061 0.56
GTF2H3
0.2
0.1
0
-1000 0 1000
0.0056 0.44
SCOC
0.4
0.2
0
-1000 0 1000
0.1 0.88
RLF
0.3
0.15
0
-1000 0 1000
0.015 0.5
MBOAT2
0.3
0.15
0
-1000 0 1000
0.0048 0.4
SDHAF4
0.3
0.15
0
-1000 0 1000
0.019 0.51
GABBR1
0.2
0.1
0
-1000 0 1000
0.0067 0.49
SELENOI
0.16
0.08
0
-1000 0 1000
0.012 0.39
HLA-C
0.3
0.15
0
-1000 0 1000
0.0078 0.53
CLEC11A
0.3
0.15
0
-1000 0 1000
0.014 0.35
ZNF616
0.16
0.08
0
-1000 0 1000
0.00065 0.29
LONP2
0.3
0.15
0
-1000 0 1000
0.012 0.41
ZC3H6
0.12
0.06
0
-1000 0 1000
0.00096 0.34
URB1
0.2
0.1
0
-1000 0 1000
0.003 0.37
KLHDC2
0.4
0.2
0
-1000 0 1000
0.042 0.56
INKA1
0.16
0.08
0
-1000 0 1000
2e-05 0.23
RPSA2
0.3
0.15
0
-1000 0 1000
0.087 0.7
NCS1
0.16
0.08
0
-1000 0 1000
0.0021 0.32
DNAL1
0.16
0.08
0
-1000 0 1000
0.0061 0.38
PSPH
0.2
0.1
0
-1000 0 1000
0.0039 0.33
PTPN2
0.3
0.15
0
-1000 0 1000
0.059 0.58
MRPS36
0.4
0.2
0
-1000 0 1000
0.033 0.58
PPME1
0.3
0.15
0
-1000 0 1000
0.041 0.61
ZNF121
0.3
0.15
0
-1000 0 1000
0.021 0.57
NSMCE2
0.3
0.15
0
-1000 0 1000
0.041 0.61

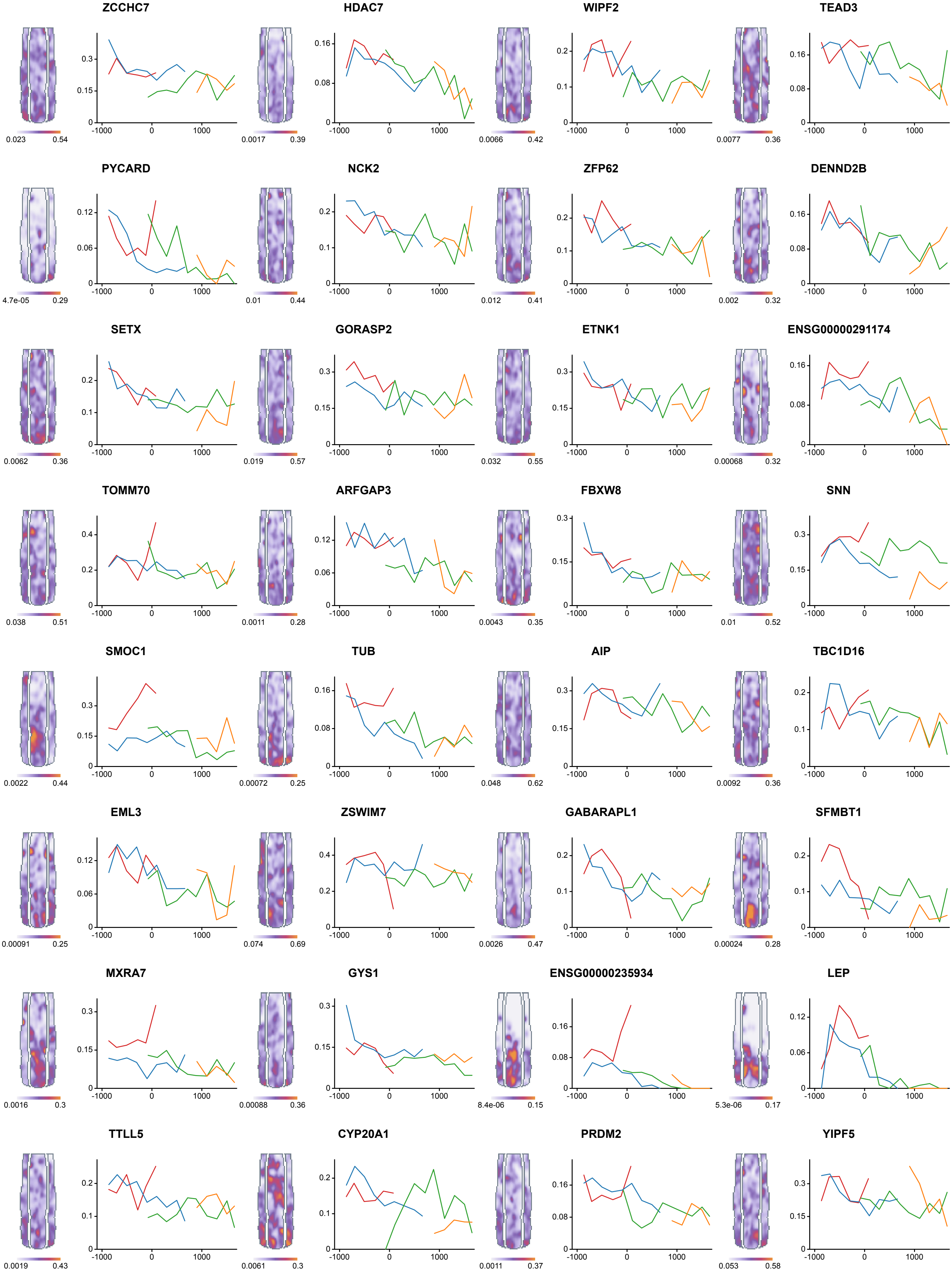

ZCCHC7
0.023 0.54
0 0.15 0.3
-1000 0 1000
HDAC7
0.0017 0.39
0 0.08 0.16
-1000 0 1000
WIPF2
0.0066 0.42
0 0.1 0.2
-1000 0 1000
TEAD3
0.0077 0.36
0 0.08 0.16
-1000 0 1000
PYCARD
4.7e-05 0.29
0 0.06 0.12
-1000 0 1000
NCK2
0.01 0.44
0 0.1 0.2
-1000 0 1000
ZFP62
0.012 0.41
0 0.1 0.2
-1000 0 1000
DENND2B
0.002 0.32
0 0.08 0.16
-1000 0 1000
SETX
0.0062 0.36
0 0.1 0.2
-1000 0 1000
GORASP2
0.019 0.57
0 0.15 0.3
-1000 0 1000
ETNK1
0.032 0.55
0 0.15 0.3
-1000 0 1000
ENSG00000291174
0.00068 0.32
0 0.08 0.16
-1000 0 1000
TOMM70
0.038 0.51
0 0.2 0.4
-1000 0 1000
ARFGAP3
0.0011 0.28
0 0.06 0.12
-1000 0 1000
FBXW8
0.0043 0.35
0 0.15 0.3
-1000 0 1000
SNN
0.01 0.52
0 0.15 0.3
-1000 0 1000
SMOC1
0.0022 0.44
0 0.15 0.3
-1000 0 1000
TUB
0.00072 0.25
0 0.08 0.16
-1000 0 1000
AIP
0.048 0.62
0 0.15 0.3
-1000 0 1000
TBC1D16
0.0092 0.36
0 0.1 0.2
-1000 0 1000
EML3
0.00091 0.25
0 0.06 0.12
-1000 0 1000
ZSWIM7
0.074 0.69
0 0.2 0.4
-1000 0 1000
GABARAPL1
0.0026 0.47
0 0.1 0.2
-1000 0 1000
SFMBT1
0.00024 0.28
0 0.1 0.2
-1000 0 1000
MXRA7
0.0016 0.3
0 0.15 0.3
-1000 0 1000
GYS1
0.00088 0.36
0 0.15 0.3
-1000 0 1000
ENSG00000235934
8.4e-06 0.15
0 0.08 0.16
-1000 0 1000
LEP
5.3e-06 0.17
0 0.06 0.12
-1000 0 1000
TTLL5
0.0019 0.43
0 0.1 0.2
-1000 0 1000
CYP20A1
0.0061 0.3
0 0.1 0.2
-1000 0 1000
PRDM2
0.0011 0.37
0 0.08 0.16
-1000 0 1000
YIPF5
0.053 0.58
0 0.15 0.3
-1000 0 1000

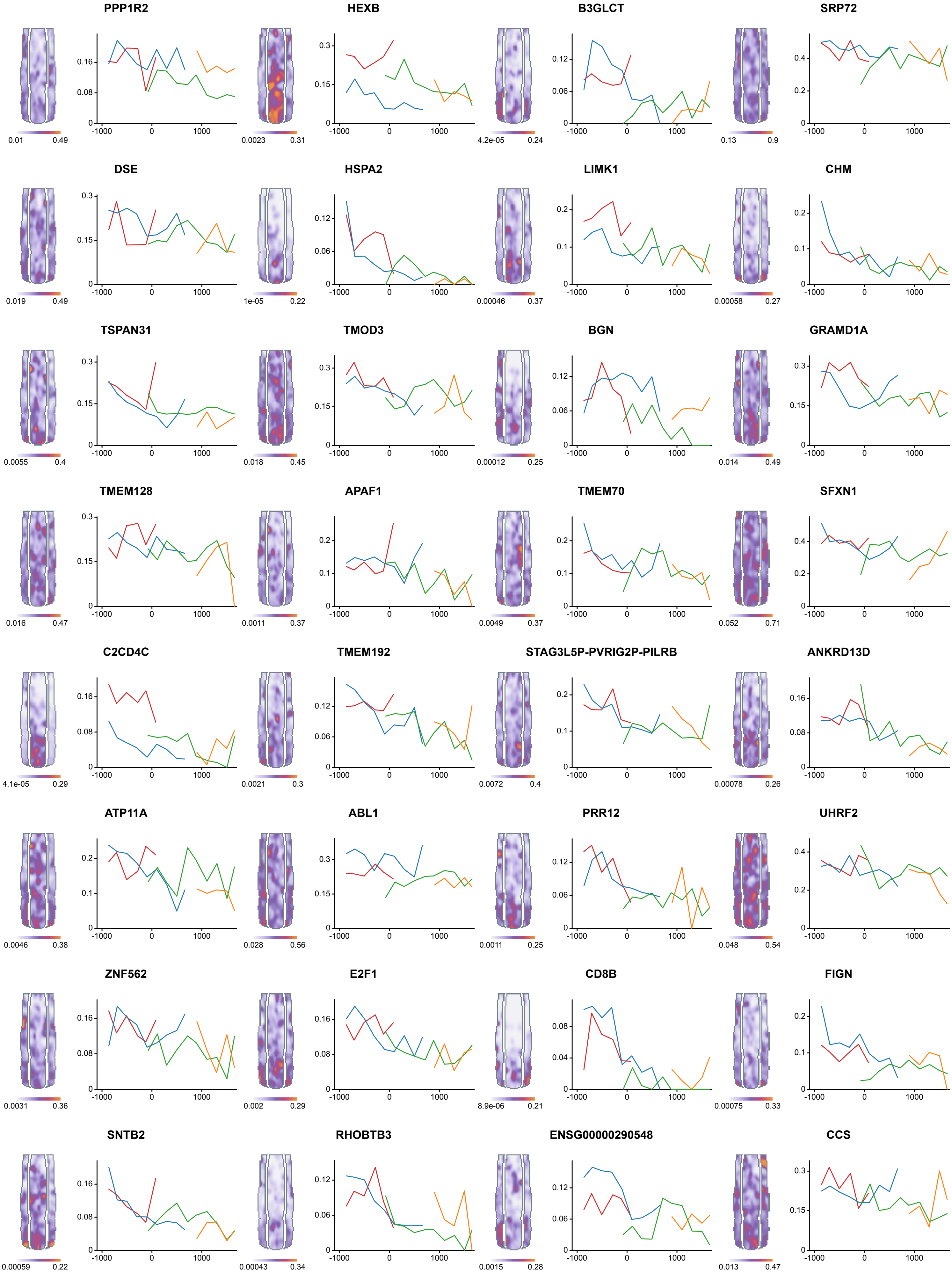

PPP1R2
0.16
0.08
0
-1000 0 1000
0.01 0.49

HEXB
0.3
0.15
0
-1000 0 1000
0.0023 0.31

B3GLCT
0.12
0.06
0
-1000 0 1000
4.2e-05 0.24

SRP72
0.4
0.2
0
-1000 0 1000
0.13 0.9

DSE
0.3
0.15
0
-1000 0 1000
0.019 0.49

HSPA2
0.12
0.06
0
-1000 0 1000
1e-05 0.22

LIMK1
0.2
0.1
0
-1000 0 1000
0.00046 0.37

CHM
0.2
0.1
0
-1000 0 1000
0.00058 0.27

TSPAN31
0.3
0.15
0
-1000 0 1000
0.0055 0.4

TMOD3
0.3
0.15
0
-1000 0 1000
0.018 0.45

BGN
0.12
0.06
0
-1000 0 1000
0.00012 0.25

GRAMD1A
0.3
0.15
0
-1000 0 1000
0.014 0.49

TMEM128
0.3
0.15
0
-1000 0 1000
0.016 0.47

APAF1
0.2
0.1
0
-1000 0 1000
0.0011 0.37

TMEM70
0.2
0.1
0
-1000 0 1000
0.0049 0.37

SFXN1
0.4
0.2
0
-1000 0 1000
0.052 0.71

C2CD4C
0.16
0.08
0
-1000 0 1000
4.1e-05 0.29

TMEM192
0.12
0.06
0
-1000 0 1000
0.0021 0.3

STAG3L5P-PVRIG2P-PILRB
0.2
0.1
0
-1000 0 1000
0.0072 0.4

ANKRD13D
0.16
0.08
0
-1000 0 1000
0.00078 0.26

ATP11A
0.2
0.1
0
-1000 0 1000
0.0046 0.38

ABL1
0.3
0.15
0
-1000 0 1000
0.028 0.56

PRR12
0.12
0.06
0
-1000 0 1000
0.0011 0.25

UHRF2
0.4
0.2
0
-1000 0 1000
0.048 0.54

ZNF562
0.16
0.08
0
-1000 0 1000
0.0031 0.36

E2F1
0.16
0.08
0
-1000 0 1000
0.002 0.29

CD8B
0.08
0.04
0
-1000 0 1000
8.9e-06 0.21

FIGN
0.2
0.1
0
-1000 0 1000
0.00075 0.33

SNTB2
0.16
0.08
0
-1000 0 1000
0.00059 0.22

RHOBTB3
0.12
0.06
0
-1000 0 1000
0.00043 0.34

ENSG00000290548
0.12
0.06
0
-1000 0 1000
0.0015 0.28

CCS
0.3
0.15
0
-1000 0 1000
0.013 0.47

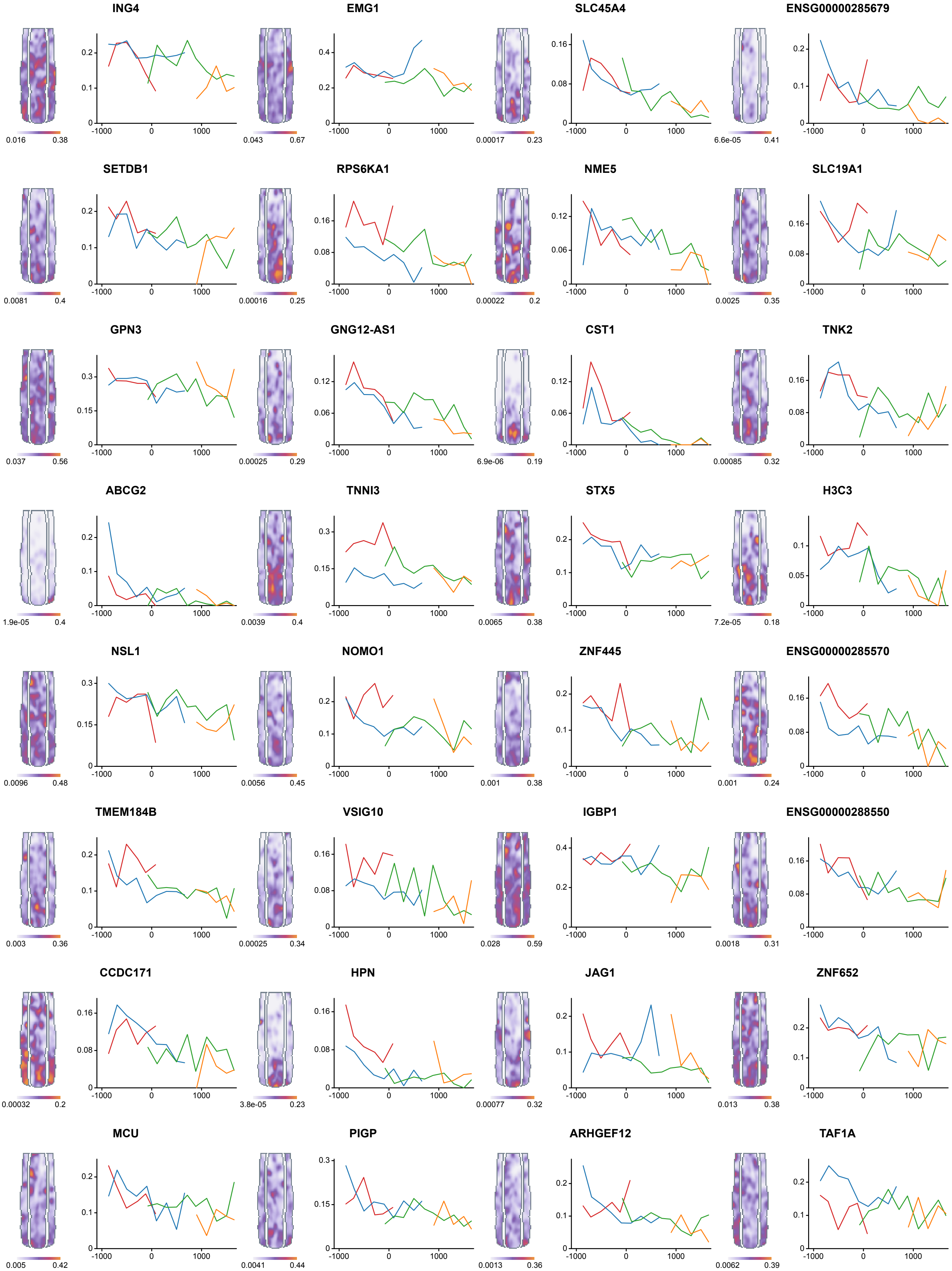

ING4
0.2 0.1 0
-1000 0 1000
0.016 0.38
EMG1
0.4 0.2 0
-1000 0 1000
0.043 0.67
SLC45A4
0.16 0.08 0
-1000 0 1000
0.00017 0.23
ENSG00000285679
0.2 0.1 0
-1000 0 1000
6.6e-05 0.41
SETDB1
0.2 0.1 0
-1000 0 1000
0.0081 0.4
RPS6KA1
0.16 0.08 0
-1000 0 1000
0.00016 0.25
NME5
0.12 0.06 0
-1000 0 1000
0.00022 0.2
SLC19A1
0.16 0.08 0
-1000 0 1000
0.0025 0.35
GPN3
0.3 0.15 0
-1000 0 1000
0.037 0.56
GNG12-AS1
0.12 0.06 0
-1000 0 1000
0.00025 0.29
CST1
0.12 0.06 0
-1000 0 1000
6.9e-06 0.19
TNK2
0.16 0.08 0
-1000 0 1000
0.00085 0.32
ABCG2
0.2 0.1 0
-1000 0 1000
1.9e-05 0.4
TNNI3
0.3 0.15 0
-1000 0 1000
0.0039 0.4
STX5
0.2 0.1 0
-1000 0 1000
0.0065 0.38
H3C3
0.1 0.05 0
-1000 0 1000
7.2e-05 0.18
NSL1
0.3 0.15 0
-1000 0 1000
0.0096 0.48
NOMO1
0.2 0.1 0
-1000 0 1000
0.0056 0.45
ZNF445
0.2 0.1 0
-1000 0 1000
0.001 0.38
ENSG00000285570
0.16 0.08 0
-1000 0 1000
0.001 0.24
TMEM184B
0.2 0.1 0
-1000 0 1000
0.003 0.36
VSIG10
0.16 0.08 0
-1000 0 1000
0.00025 0.34
IGBP1
0.4 0.2 0
-1000 0 1000
0.028 0.59
ENSG00000288550
0.16 0.08 0
-1000 0 1000
0.0018 0.31
CCDC171
0.16 0.08 0
-1000 0 1000
0.00032 0.2
HPN
0.16 0.08 0
-1000 0 1000
3.8e-05 0.23
JAG1
0.2 0.1 0
-1000 0 1000
0.00077 0.32
ZNF652
0.2 0.1 0
-1000 0 1000
0.013 0.38
MCU
0.2 0.1 0
-1000 0 1000
0.005 0.42
PIGP
0.3 0.15 0
-1000 0 1000
0.0041 0.44
ARHGEF12
0.2 0.1 0
-1000 0 1000
0.0013 0.36
TAF1A
0.2 0.1 0
-1000 0 1000
0.0062 0.39

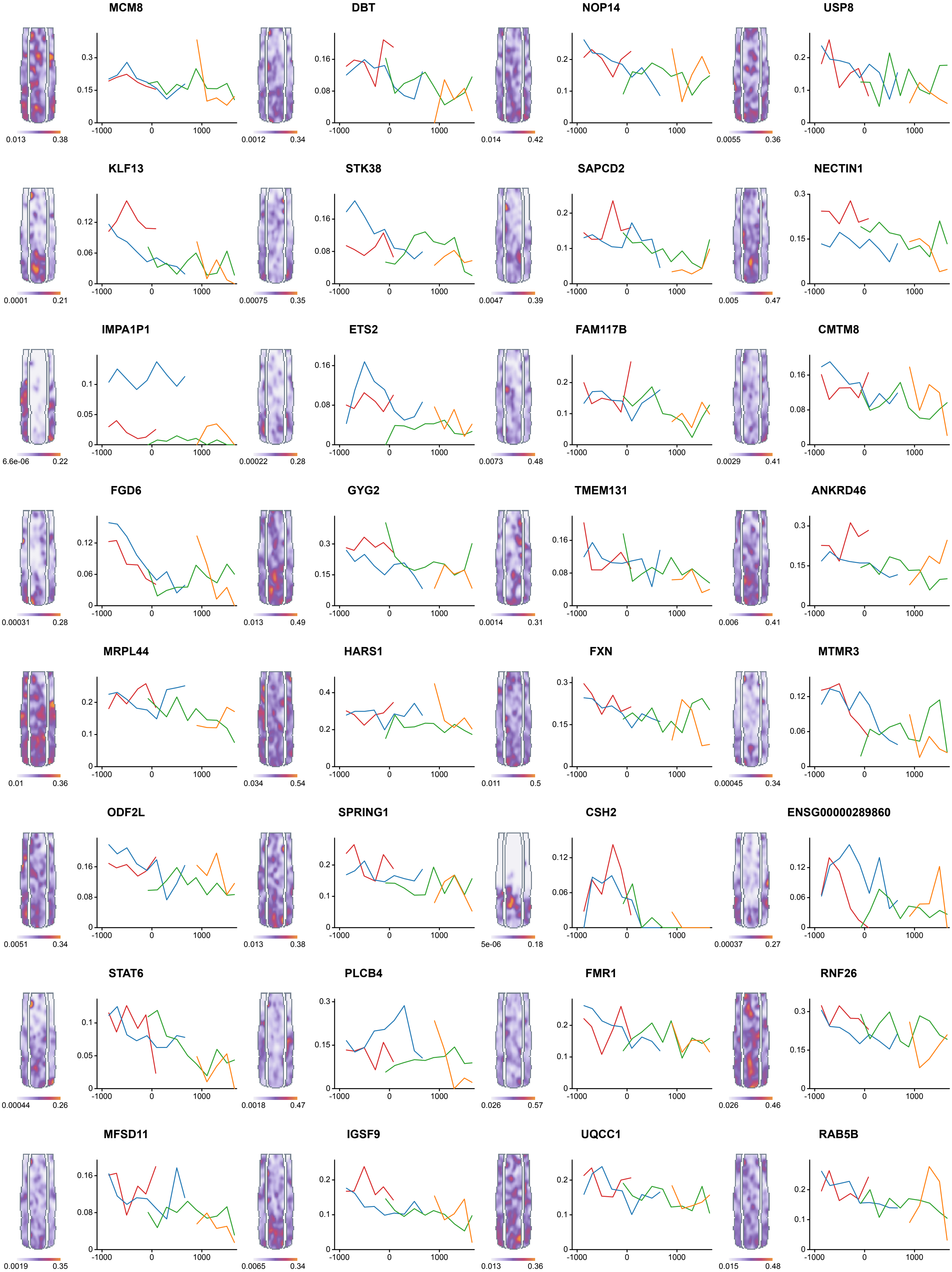

MCM8
0.3
0.15
0
-1000 0 1000
0.013 0.38

DBT
0.16
0.08
0
-1000 0 1000
0.0012 0.34

NOP14
0.2
0.1
0
-1000 0 1000
0.014 0.42

USP8
0.2
0.1
0
-1000 0 1000
0.0055 0.36

KLF13
0.12
0.06
0
-1000 0 1000
0.0001 0.21

STK38
0.16
0.08
0
-1000 0 1000
0.00075 0.35

SAPCD2
0.2
0.1
0
-1000 0 1000
0.0047 0.39

NECTIN1
0.3
0.15
0
-1000 0 1000
0.005 0.47

IMPA1P1
0.1
0.05
0
-1000 0 1000
6.6e-06 0.22

ETS2
0.16
0.08
0
-1000 0 1000
0.00022 0.28

FAM117B
0.2
0.1
0
-1000 0 1000
0.0073 0.48

CMTM8
0.16
0.08
0
-1000 0 1000
0.0029 0.41

FGD6
0.12
0.06
0
-1000 0 1000
0.00031 0.28

GYG2
0.3
0.15
0
-1000 0 1000
0.013 0.49

TMEM131
0.16
0.08
0
-1000 0 1000
0.0014 0.31

ANKRD46
0.3
0.15
0
-1000 0 1000
0.006 0.41

MRPL44
0.2
0.1
0
-1000 0 1000
0.01 0.36

HARS1
0.4
0.2
0
-1000 0 1000
0.034 0.54

FXN
0.3
0.15
0
-1000 0 1000
0.011 0.5

MTMR3
0.12
0.06
0
-1000 0 1000
0.00045 0.34

ODF2L
0.16
0.08
0
-1000 0 1000
0.0051 0.34

SPRING1
0.2
0.1
0
-1000 0 1000
0.013 0.38

CSH2
0.12
0.06
0
-1000 0 1000
5e-06 0.18

ENSG00000289860
0.12
0.06
0
-1000 0 1000
0.00037 0.27

STAT6
0.1
0.05
0
-1000 0 1000
0.00044 0.26

PLCB4
0.3
0.15
0
-1000 0 1000
0.0018 0.47

FMR1
0.2
0.1
0
-1000 0 1000
0.026 0.57

RNF26
0.3
0.15
0
-1000 0 1000
0.026 0.46

MFSD11
0.16
0.08
0
-1000 0 1000
0.0019 0.35

IGSF9
0.2
0.1
0
-1000 0 1000
0.0065 0.34

UQCC1
0.2
0.1
0
-1000 0 1000
0.013 0.36

RAB5B
0.2
0.1
0
-1000 0 1000
0.015 0.48

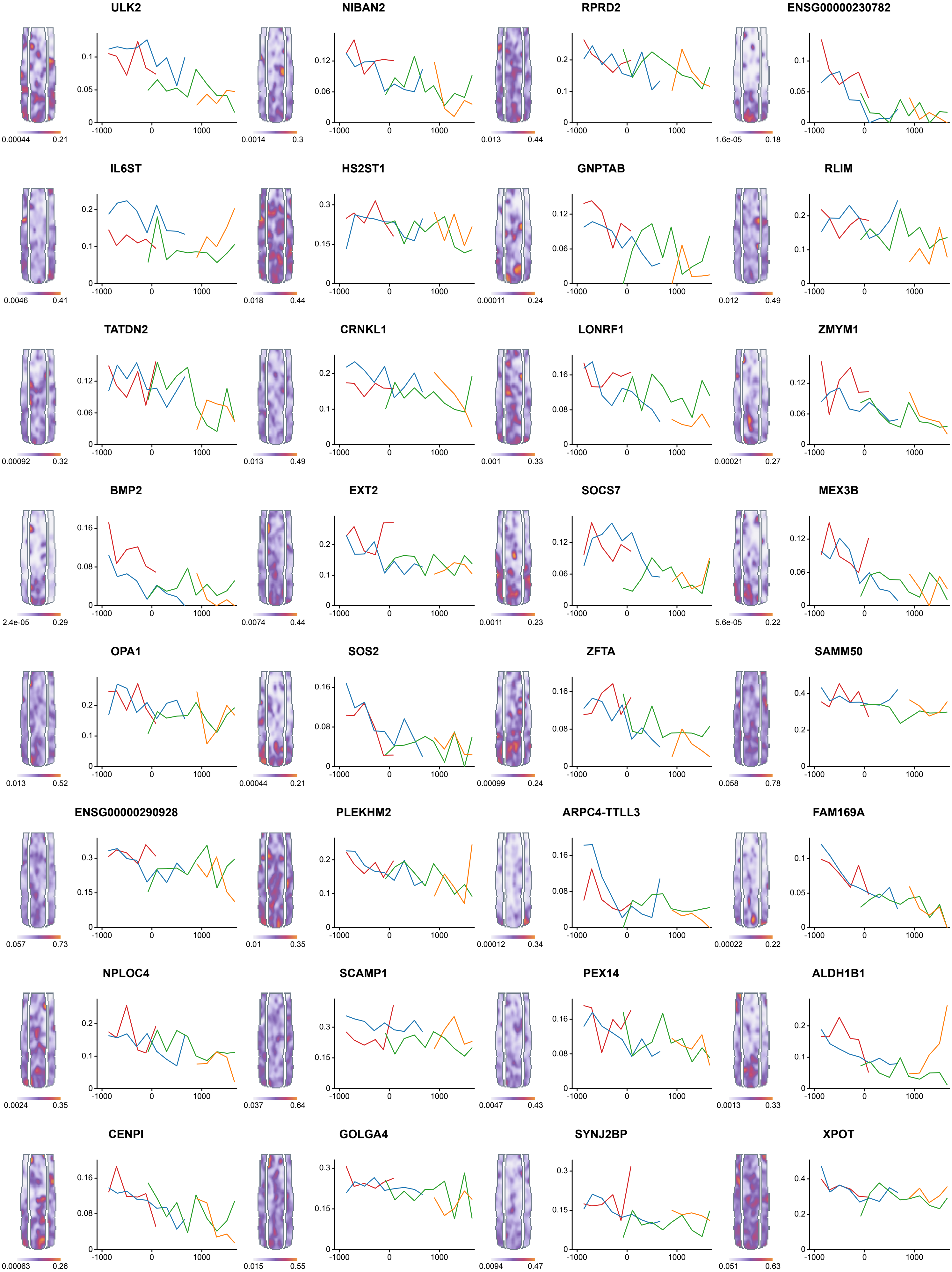

ULK2
0.1
0.05
0
-1000 0 1000
0.00044 0.21
NIBAN2
0.12
0.06
0
-1000 0 1000
0.0014 0.3
RPRD2
0.2
0.1
0
-1000 0 1000
0.013 0.44
ENSG00000230782
0.1
0.05
0
-1000 0 1000
1.6e-05 0.18
IL6ST
0.2
0.1
0
-1000 0 1000
0.0046 0.41
HS2ST1
0.3
0.15
0
-1000 0 1000
0.018 0.44
GNPTAB
0.12
0.06
0
-1000 0 1000
0.00011 0.24
RLIM
0.2
0.1
0
-1000 0 1000
0.012 0.49
TATDN2
0.12
0.06
0
-1000 0 1000
0.00092 0.32
CRNKL1
0.2
0.1
0
-1000 0 1000
0.013 0.49
LONRF1
0.16
0.08
0
-1000 0 1000
0.001 0.33
ZMYM1
0.12
0.06
0
-1000 0 1000
0.00021 0.27
BMP2
0.16
0.08
0
-1000 0 1000
2.4e-05 0.29
EXT2
0.2
0.1
0
-1000 0 1000
0.0074 0.44
SOCS7
0.12
0.06
0
-1000 0 1000
0.0011 0.23
MEX3B
0.12
0.06
0
-1000 0 1000
5.6e-05 0.22
OPA1
0.2
0.1
0
-1000 0 1000
0.013 0.52
SOS2
0.16
0.08
0
-1000 0 1000
0.00044 0.21
ZFTA
0.16
0.08
0
-1000 0 1000
0.00099 0.24
SAMM50
0.4
0.2
0
-1000 0 1000
0.058 0.78
ENSG00000290928
0.3
0.15
0
-1000 0 1000
0.057 0.73
PLEKHM2
0.2
0.1
0
-1000 0 1000
0.01 0.35
ARPC4-TTLL3
0.16
0.08
0
-1000 0 1000
0.00012 0.34
FAM169A
0.1
0.05
0
-1000 0 1000
0.00022 0.22
NPLOC4
0.2
0.1
0
-1000 0 1000
0.0024 0.35
SCAMP1
0.3
0.15
0
-1000 0 1000
0.037 0.64
PEX14
0.16
0.08
0
-1000 0 1000
0.0047 0.43
ALDH1B1
0.2
0.1
0
-1000 0 1000
0.0013 0.33
CENPI
0.16
0.08
0
-1000 0 1000
0.00063 0.26
GOLGA4
0.3
0.15
0
-1000 0 1000
0.015 0.55
SYNJ2BP
0.3
0.15
0
-1000 0 1000
0.0094 0.47
XPOT
0.4
0.2
0
-1000 0 1000
0.051 0.63

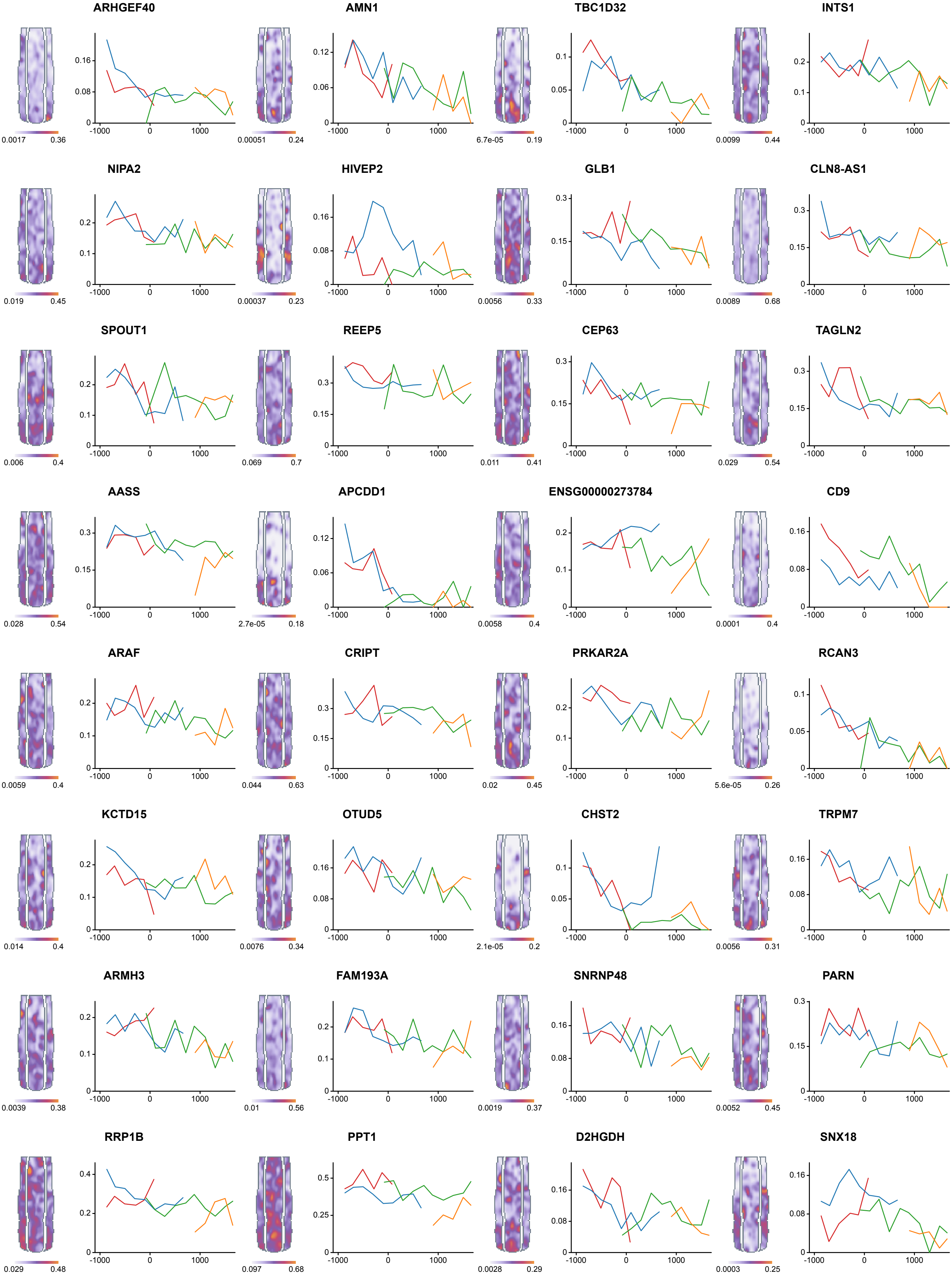

ARHGEF40
0.0017 0.36
0 0.08 0.16
-1000 0 1000

AMN1
0.00051 0.24
0 0.06 0.12
-1000 0 1000

TBC1D32
6.7e-05 0.19
0 0.05 0.1
-1000 0 1000

INTS1
0.0099 0.44
0 0.1 0.2
-1000 0 1000

NIPA2
0.019 0.45
0 0.1 0.2
-1000 0 1000

HIVEP2
0.00037 0.23
0 0.08 0.16
-1000 0 1000

GLB1
0.0056 0.33
0 0.15 0.3
-1000 0 1000

CLN8-AS1
0.0089 0.68
0 0.15 0.3
-1000 0 1000

SPOUT1
0.006 0.4
0 0.1 0.2
-1000 0 1000

REEP5
0.069 0.7
0 0.15 0.3
-1000 0 1000

CEP63
0.011 0.41
0 0.15 0.3
-1000 0 1000

TAGLN2
0.029 0.54
0 0.15 0.3
-1000 0 1000

AASS
0.028 0.54
0 0.15 0.3
-1000 0 1000

APCDD1
2.7e-05 0.18
0 0.06 0.12
-1000 0 1000

ENSG00000273784
0.0058 0.4
0 0.1 0.2
-1000 0 1000

CD9
0.0001 0.4
0 0.08 0.16
-1000 0 1000

ARAF
0.0059 0.4
0 0.1 0.2
-1000 0 1000

CRIPT
0.044 0.63
0 0.15 0.3
-1000 0 1000

PRKAR2A
0.02 0.45
0 0.1 0.2
-1000 0 1000

RCAN3
5.6e-05 0.26
0 0.05 0.1
-1000 0 1000

KCTD15
0.014 0.4
0 0.1 0.2
-1000 0 1000

OTUD5
0.0076 0.34
0 0.08 0.16
-1000 0 1000

CHST2
2.1e-05 0.2
0 0.05 0.1
-1000 0 1000

TRPM7
0.0056 0.31
0 0.08 0.16
-1000 0 1000

ARMH3
0.0039 0.38
0 0.1 0.2
-1000 0 1000

FAM193A
0.01 0.56
0 0.1 0.2
-1000 0 1000

SNRNP48
0.0019 0.37
0 0.08 0.16
-1000 0 1000

PARN
0.0052 0.45
0 0.15 0.3
-1000 0 1000

RRP1B
0.029 0.48
0 0.2 0.4
-1000 0 1000

PPT1
0.097 0.68
0 0.25 0.5
-1000 0 1000

D2HGDH
0.0028 0.29
0 0.08 0.16
-1000 0 1000

SNX18
0.0003 0.25
0 0.08 0.16
-1000 0 1000

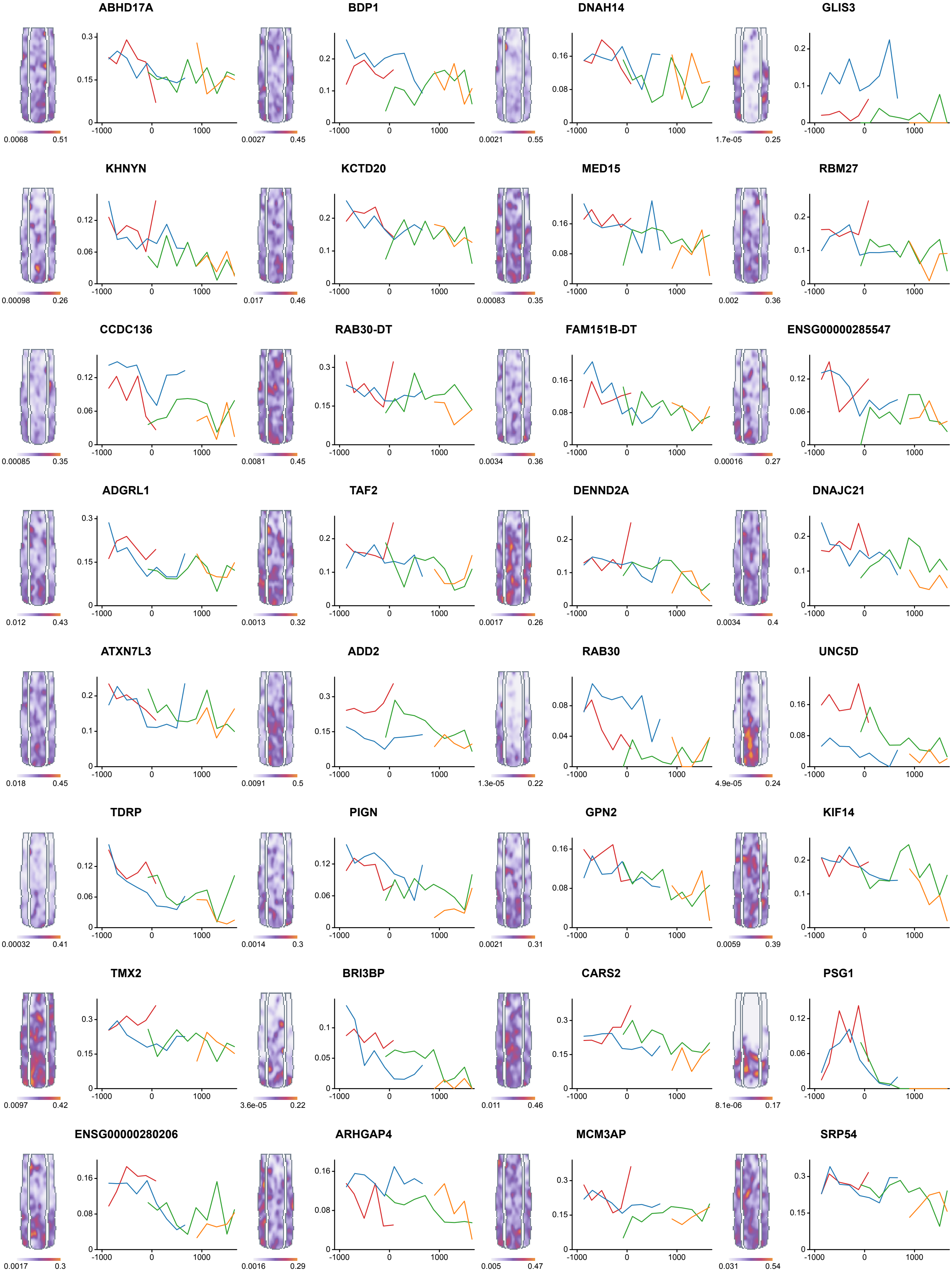

ABHD17A
0.3
0.15
0
-1000 0 1000
0.0068 0.51
BDP1
0.2
0.1
0
-1000 0 1000
0.0027 0.45
DNAH14
0.16
0.08
0
-1000 0 1000
0.0021 0.55
GLIS3
0.2
0.1
0
-1000 0 1000
1.7e-05 0.25
KHNYN
0.12
0.06
0
-1000 0 1000
0.00098 0.26
KCTD20
0.2
0.1
0
-1000 0 1000
0.017 0.46
MED15
0.16
0.08
0
-1000 0 1000
0.00083 0.35
RBM27
0.2
0.1
0
-1000 0 1000
0.002 0.36
CCDC136
0.12
0.06
0
-1000 0 1000
0.00085 0.35
RAB30-DT
0.3
0.15
0
-1000 0 1000
0.0081 0.45
FAM151B-DT
0.16
0.08
0
-1000 0 1000
0.0034 0.36
ENSG00000285547
0.12
0.06
0
-1000 0 1000
0.00016 0.27
ADGRL1
0.3
0.15
0
-1000 0 1000
0.012 0.43
TAF2
0.2
0.1
0
-1000 0 1000
0.0013 0.32
DENND2A
0.2
0.1
0
-1000 0 1000
0.0017 0.26
DNAJC21
0.2
0.1
0
-1000 0 1000
0.0034 0.4
ATXN7L3
0.2
0.1
0
-1000 0 1000
0.018 0.45
ADD2
0.3
0.15
0
-1000 0 1000
0.0091 0.5
RAB30
0.08
0.04
0
-1000 0 1000
1.3e-05 0.22
UNC5D
0.16
0.08
0
-1000 0 1000
4.9e-05 0.24
TDRP
0.12
0.06
0
-1000 0 1000
0.00032 0.41
PIGN
0.12
0.06
0
-1000 0 1000
0.0014 0.3
GPN2
0.16
0.08
0
-1000 0 1000
0.0021 0.31
KIF14
0.2
0.1
0
-1000 0 1000
0.0059 0.39
TMX2
0.3
0.15
0
-1000 0 1000
0.0097 0.42
BRI3BP
0.1
0.05
0
-1000 0 1000
3.6e-05 0.22
CARS2
0.3
0.15
0
-1000 0 1000
0.011 0.46
PSG1
0.12
0.06
0
-1000 0 1000
8.1e-06 0.17
ENSG00000280206
0.16
0.08
0
-1000 0 1000
0.0017 0.3
ARHGAP4
0.16
0.08
0
-1000 0 1000
0.0016 0.29
MCM3AP
0.3
0.15
0
-1000 0 1000
0.005 0.47
SRP54
0.3
0.15
0
-1000 0 1000
0.031 0.54

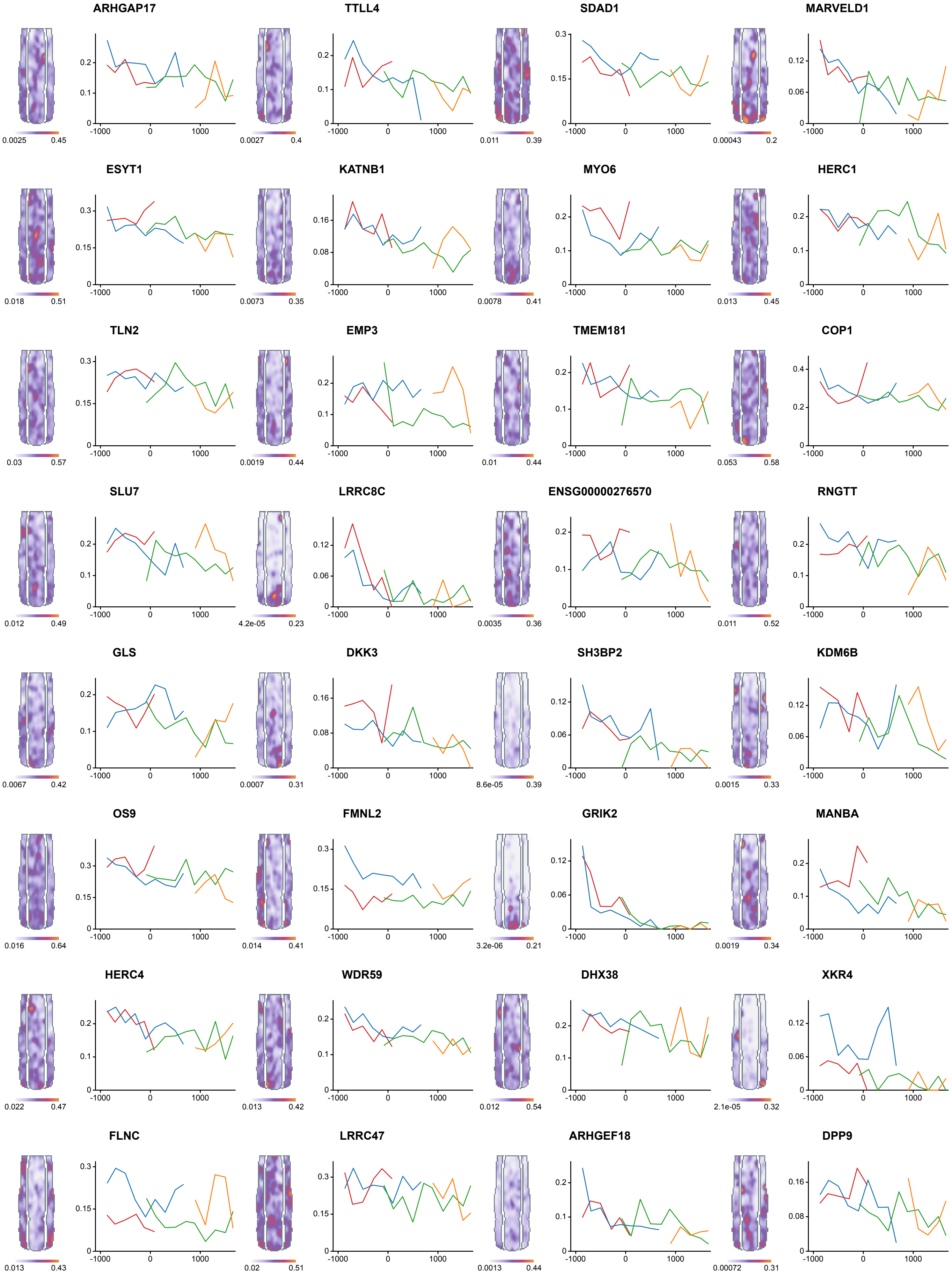

ARHGAP17
0.2
0.1
0
-1000 0 1000
0.0025 0.45

TTLL4
0.2
0.1
0
-1000 0 1000
0.0027 0.4

SDAD1
0.3
0.15
0
-1000 0 1000
0.011 0.39

MARVELD1
0.12
0.06
0
-1000 0 1000
0.00043 0.2

ESYT1
0.3
0.15
0
-1000 0 1000
0.018 0.51

KATNB1
0.16
0.08
0
-1000 0 1000
0.0073 0.35

MYO6
0.2
0.1
0
-1000 0 1000
0.0078 0.41

HERC1
0.2
0.1
0
-1000 0 1000
0.013 0.45

TLN2
0.3
0.15
0
-1000 0 1000
0.03 0.57

EMP3
0.2
0.1
0
-1000 0 1000
0.0019 0.44

TMEM181
0.2
0.1
0
-1000 0 1000
0.01 0.44

COP1
0.4
0.2
0
-1000 0 1000
0.053 0.58

SLU7
0.2
0.1
0
-1000 0 1000
0.012 0.49

LRRC8C
0.12
0.06
0
-1000 0 1000
4.2e-05 0.23

ENSG00000276570
0.2
0.1
0
-1000 0 1000
0.0035 0.36

RNGTT
0.2
0.1
0
-1000 0 1000
0.011 0.52

GLS
0.2
0.1
0
-1000 0 1000
0.0067 0.42

DKK3
0.16
0.08
0
-1000 0 1000
0.0007 0.31

SH3BP2
0.12
0.06
0
-1000 0 1000
8.6e-05 0.39

KDM6B
0.12
0.06
0
-1000 0 1000
0.0015 0.33

OS9
0.3
0.15
0
-1000 0 1000
0.016 0.64

FMNL2
0.3
0.15
0
-1000 0 1000
0.014 0.41

GRIK2
0.12
0.06
0
-1000 0 1000
3.2e-06 0.21

MANBA
0.2
0.1
0
-1000 0 1000
0.0019 0.34

HERC4
0.2
0.1
0
-1000 0 1000
0.022 0.47

WDR59
0.2
0.1
0
-1000 0 1000
0.013 0.42

DHX38
0.2
0.1
0
-1000 0 1000
0.012 0.54

XKR4
0.12
0.06
0
-1000 0 1000
2.1e-05 0.32

FLNC
0.3
0.15
0
-1000 0 1000
0.013 0.43

LRRC47
0.3
0.15
0
-1000 0 1000
0.02 0.51

ARHGEF18
0.2
0.1
0
-1000 0 1000
0.0013 0.44

DPP9
0.16
0.08
0
-1000 0 1000
0.00072 0.31

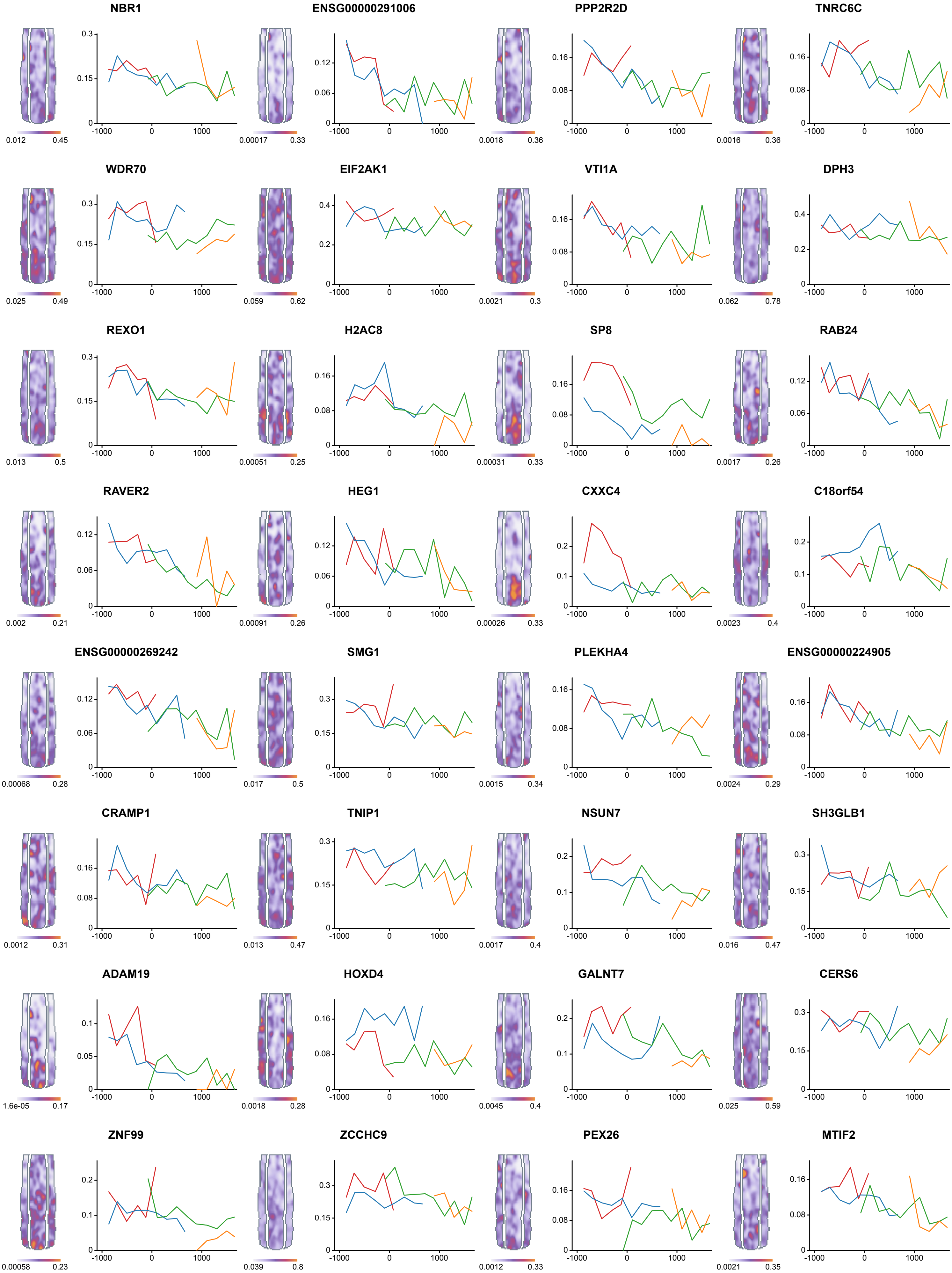

NBR1
0.3 0.15 0
-1000 0 1000
0.012 0.45

ENSG00000291006
0.12 0.06 0
-1000 0 1000
0.00017 0.33

PPP2R2D
0.16 0.08 0
-1000 0 1000
0.0018 0.36

TNRC6C
0.16 0.08 0
-1000 0 1000
0.0016 0.36

WDR70
0.3 0.15 0
-1000 0 1000
0.025 0.49

EIF2AK1
0.4 0.2 0
-1000 0 1000
0.059 0.62

VTI1A
0.16 0.08 0
-1000 0 1000
0.0021 0.3

DPH3
0.4 0.2 0
-1000 0 1000
0.062 0.78

REXO1
0.3 0.15 0
-1000 0 1000
0.013 0.5

H2AC8
0.16 0.08 0
-1000 0 1000
0.00051 0.25

SP8
0.16 0.08 0
-1000 0 1000
0.00031 0.33

RAB24
0.12 0.06 0
-1000 0 1000
0.0017 0.26

RAVER2
0.12 0.06 0
-1000 0 1000
0.002 0.21

HEG1
0.12 0.06 0
-1000 0 1000
0.00091 0.26

CXXC4
0.2 0.1 0
-1000 0 1000
0.00026 0.33

C18orf54
0.2 0.1 0
-1000 0 1000
0.0023 0.4

ENSG00000269242
0.12 0.06 0
-1000 0 1000
0.00068 0.28

SMG1
0.3 0.15 0
-1000 0 1000
0.017 0.5

PLEKHA4
0.16 0.08 0
-1000 0 1000
0.0015 0.34

ENSG00000224905
0.16 0.08 0
-1000 0 1000
0.0024 0.29

CRAMP1
0.16 0.08 0
-1000 0 1000
0.0012 0.31

TNIP1
0.3 0.15 0
-1000 0 1000
0.013 0.47

NSUN7
0.2 0.1 0
-1000 0 1000
0.0017 0.4

SH3GLB1
0.3 0.15 0
-1000 0 1000
0.016 0.47

ADAM19
0.1 0.05 0
-1000 0 1000
1.6e-05 0.17

HOXD4
0.16 0.08 0
-1000 0 1000
0.0018 0.28

GALNT7
0.2 0.1 0
-1000 0 1000
0.0045 0.4

CERS6
0.3 0.15 0
-1000 0 1000
0.025 0.59

ZNF99
0.2 0.1 0
-1000 0 1000
0.00058 0.23

ZCCHC9
0.3 0.15 0
-1000 0 1000
0.039 0.8

PEX26
0.16 0.08 0
-1000 0 1000
0.0012 0.33

MTIF2
0.16 0.08 0
-1000 0 1000
0.0021 0.35

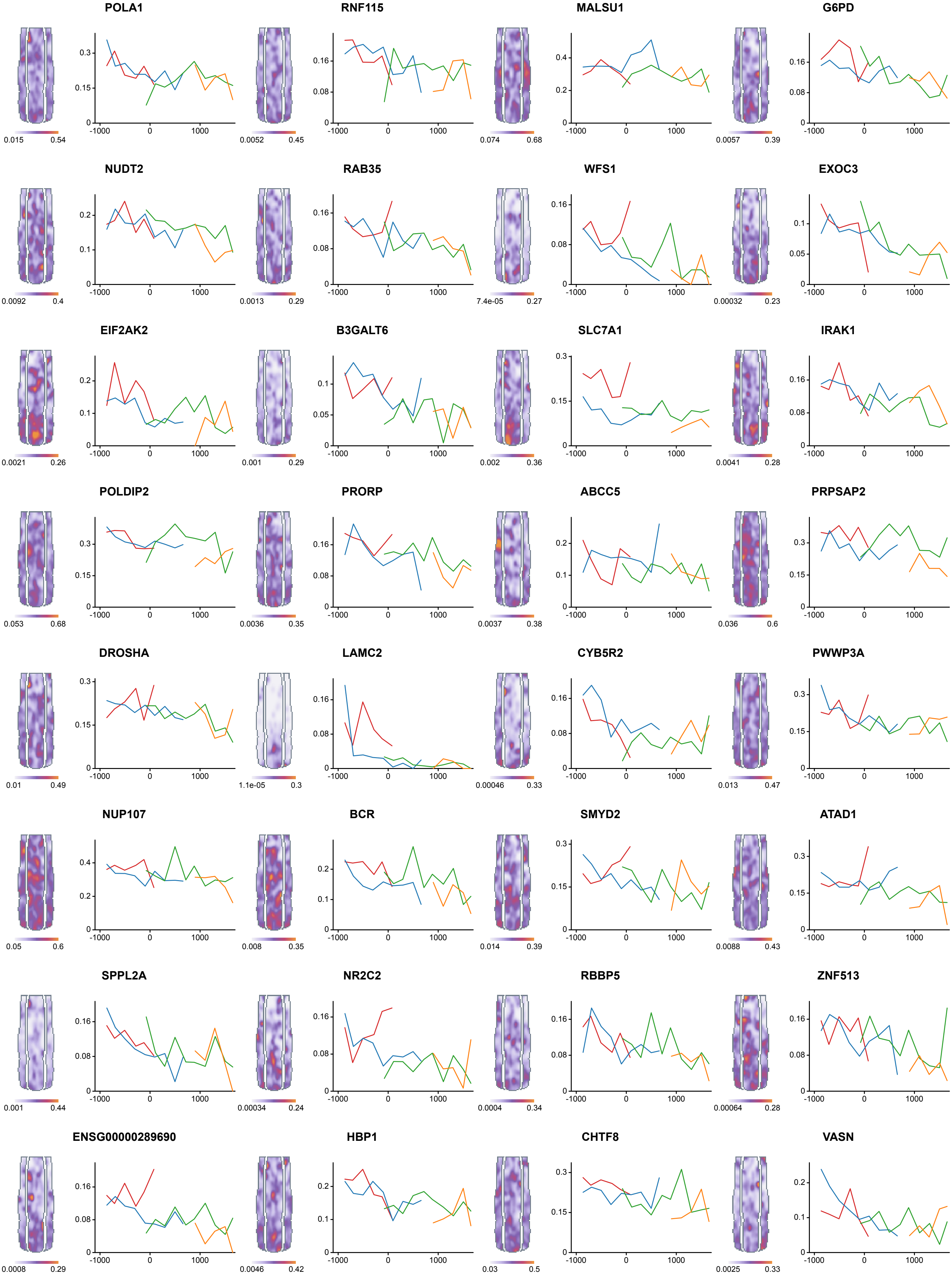

POLA1
0.3
0.15
0
-1000 0 1000
0.015 0.54
RNF115
0.16
0.08
0
-1000 0 1000
0.0052 0.45
MALSU1
0.4
0.2
0
-1000 0 1000
0.074 0.68
G6PD
0.16
0.08
0
-1000 0 1000
0.0057 0.39
NUDT2
0.2
0.1
0
-1000 0 1000
0.0092 0.4
RAB35
0.16
0.08
0
-1000 0 1000
0.0013 0.29
WFS1
0.16
0.08
0
-1000 0 1000
7.4e-05 0.27
EXOC3
0.1
0.05
0
-1000 0 1000
0.00032 0.23
EIF2AK2
0.2
0.1
0
-1000 0 1000
0.0021 0.26
B3GALT6
0.1
0.05
0
-1000 0 1000
0.001 0.29
SLC7A1
0.3
0.15
0
-1000 0 1000
0.002 0.36
IRAK1
0.16
0.08
0
-1000 0 1000
0.0041 0.28
POLDIP2
0.3
0.15
0
-1000 0 1000
0.053 0.68
PRORP
0.16
0.08
0
-1000 0 1000
0.0036 0.35
ABCC5
0.2
0.1
0
-1000 0 1000
0.0037 0.38
PRPSAP2
0.3
0.15
0
-1000 0 1000
0.036 0.6
DROSHA
0.3
0.15
0
-1000 0 1000
0.01 0.49
LAMC2
0.16
0.08
0
-1000 0 1000
1.1e-05 0.3
CYB5R2
0.16
0.08
0
-1000 0 1000
0.00046 0.33
PWWP3A
0.3
0.15
0
-1000 0 1000
0.013 0.47
NUP107
0.4
0.2
0
-1000 0 1000
0.05 0.6
BCR
0.2
0.1
0
-1000 0 1000
0.008 0.35
SMYD2
0.3
0.15
0
-1000 0 1000
0.014 0.39
ATAD1
0.3
0.15
0
-1000 0 1000
0.0088 0.43
SPPL2A
0.16
0.08
0
-1000 0 1000
0.001 0.44
NR2C2
0.16
0.08
0
-1000 0 1000
0.00034 0.24
RBBP5
0.16
0.08
0
-1000 0 1000
0.0004 0.34
ZNF513
0.16
0.08
0
-1000 0 1000
0.00064 0.28
ENSG00000289690
0.16
0.08
0
-1000 0 1000
0.0008 0.29
HBP1
0.2
0.1
0
-1000 0 1000
0.0046 0.42
CHTF8
0.3
0.15
0
-1000 0 1000
0.03 0.5
VASN
0.2
0.1
0
-1000 0 1000
0.0025 0.33

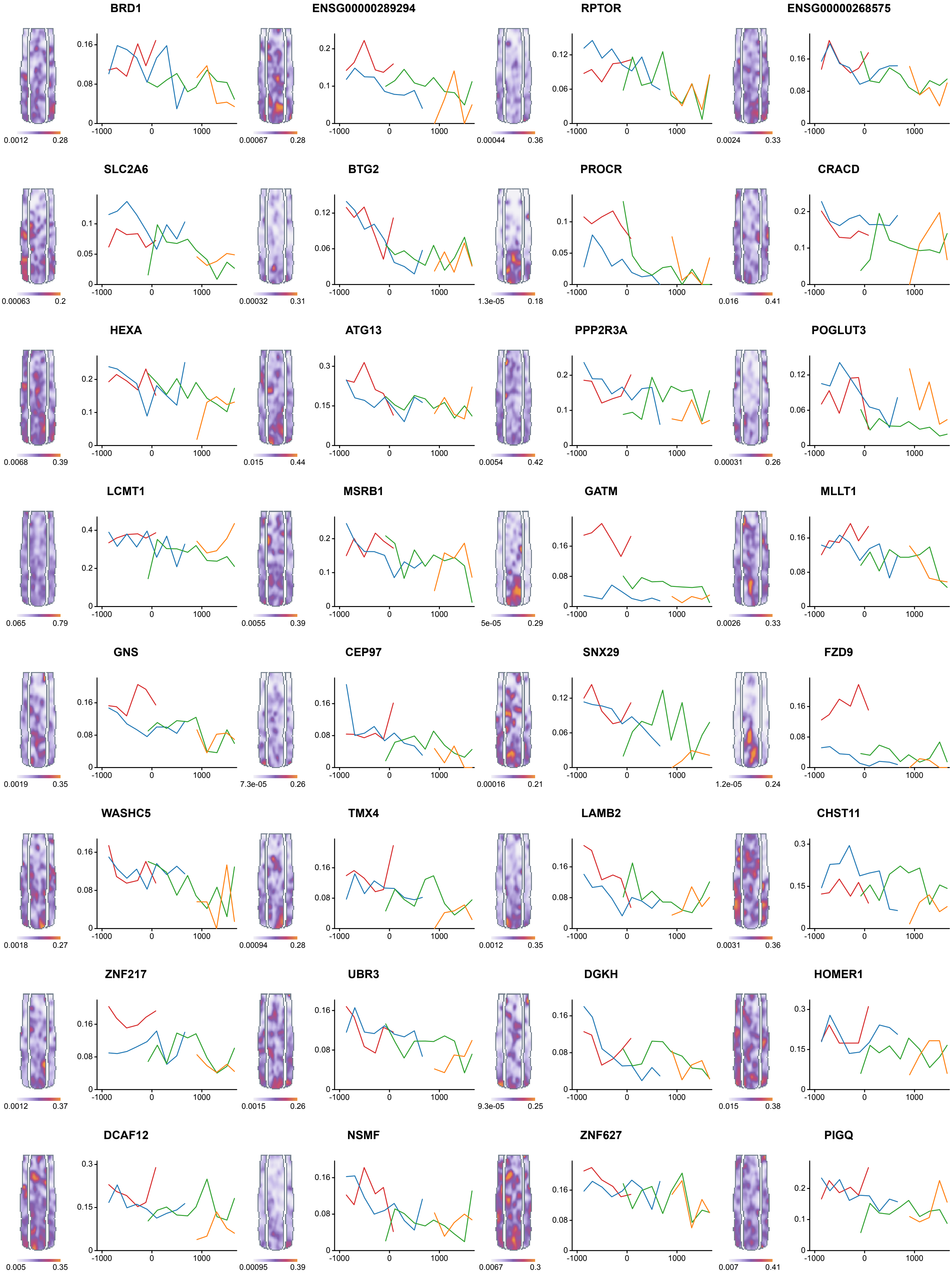

BRD1
0.16 0.08 0
-1000 0 1000
0.0012 0.28
ENSG00000289294
0.2 0.1 0
-1000 0 1000
0.00067 0.28
RPTOR
0.12 0.06 0
-1000 0 1000
0.00044 0.36
ENSG00000268575
0.16 0.08 0
-1000 0 1000
0.0024 0.33
SLC2A6
0.1 0.05 0
-1000 0 1000
0.00063 0.2
BTG2
0.12 0.06 0
-1000 0 1000
0.00032 0.31
PROCR
0.1 0.05 0
-1000 0 1000
1.3e-05 0.18
CRACD
0.2 0.1 0
-1000 0 1000
0.016 0.41
HEXA
0.2 0.1 0
-1000 0 1000
0.0068 0.39
ATG13
0.3 0.15 0
-1000 0 1000
0.015 0.44
PPP2R3A
0.2 0.1 0
-1000 0 1000
0.0054 0.42
POGLUT3
0.12 0.06 0
-1000 0 1000
0.00031 0.26
LCMT1
0.4 0.2 0
-1000 0 1000
0.065 0.79
MSRB1
0.2 0.1 0
-1000 0 1000
0.0055 0.39
GATM
0.16 0.08 0
-1000 0 1000
5e-05 0.29
MLLT1
0.16 0.08 0
-1000 0 1000
0.0026 0.33
GNS
0.16 0.08 0
-1000 0 1000
0.0019 0.35
CEP97
0.16 0.08 0
-1000 0 1000
7.3e-05 0.26
SNX29
0.12 0.06 0
-1000 0 1000
0.00016 0.21
FZD9
0.16 0.08 0
-1000 0 1000
1.2e-05 0.24
WASHC5
0.16 0.08 0
-1000 0 1000
0.0018 0.27
TMX4
0.16 0.08 0
-1000 0 1000
0.00094 0.28
LAMB2
0.16 0.08 0
-1000 0 1000
0.0012 0.35
CHST11
0.3 0.15 0
-1000 0 1000
0.0031 0.36
ZNF217
0.16 0.08 0
-1000 0 1000
0.0012 0.37
UBR3
0.16 0.08 0
-1000 0 1000
0.0015 0.26
DGKH
0.16 0.08 0
-1000 0 1000
9.3e-05 0.25
HOMER1
0.3 0.15 0
-1000 0 1000
0.015 0.38
DCAF12
0.3 0.15 0
-1000 0 1000
0.005 0.35
NSMF
0.16 0.08 0
-1000 0 1000
0.00095 0.39
ZNF627
0.16 0.08 0
-1000 0 1000
0.0067 0.3
PIGQ
0.2 0.1 0
-1000 0 1000
0.007 0.41

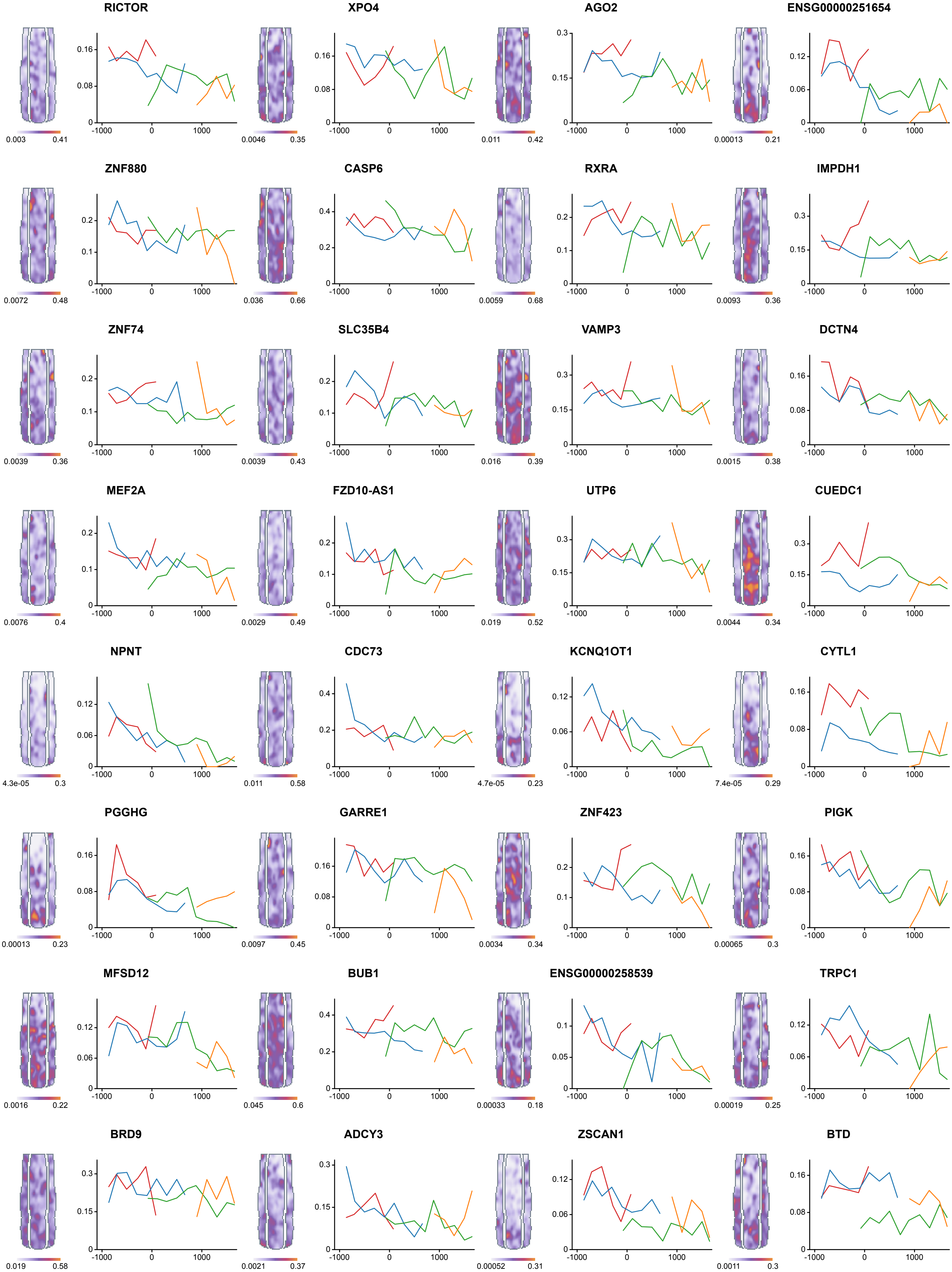

RICTOR
0.16 0.08 0
-1000 0 1000
0.003 0.41
XPO4
0.16 0.08 0
-1000 0 1000
0.0046 0.35
AGO2
0.3 0.15 0
-1000 0 1000
0.011 0.42
ENSG00000251654
0.12 0.06 0
-1000 0 1000
0.00013 0.21
ZNF880
0.2 0.1 0
-1000 0 1000
0.0072 0.48
CASP6
0.4 0.2 0
-1000 0 1000
0.036 0.66
RXRA
0.2 0.1 0
-1000 0 1000
0.0059 0.68
IMPDH1
0.3 0.15 0
-1000 0 1000
0.0093 0.36
ZNF74
0.2 0.1 0
-1000 0 1000
0.0039 0.36
SLC35B4
0.2 0.1 0
-1000 0 1000
0.0039 0.43
VAMP3
0.3 0.15 0
-1000 0 1000
0.016 0.39
DCTN4
0.16 0.08 0
-1000 0 1000
0.0015 0.38
MEF2A
0.2 0.1 0
-1000 0 1000
0.0076 0.4
FZD10-AS1
0.2 0.1 0
-1000 0 1000
0.0029 0.49
UTP6
0.3 0.15 0
-1000 0 1000
0.019 0.52
CUEDC1
0.3 0.15 0
-1000 0 1000
0.0044 0.34
NPNT
0.12 0.06 0
-1000 0 1000
4.3e-05 0.3
CDC73
0.4 0.2 0
-1000 0 1000
0.011 0.58
KCNQ1OT1
0.12 0.06 0
-1000 0 1000
4.7e-05 0.23
CYTL1
0.16 0.08 0
-1000 0 1000
7.4e-05 0.29
PGGHG
0.16 0.08 0
-1000 0 1000
0.00013 0.23
GARRE1
0.16 0.08 0
-1000 0 1000
0.0097 0.45
ZNF423
0.2 0.1 0
-1000 0 1000
0.0034 0.34
PIGK
0.16 0.08 0
-1000 0 1000
0.00065 0.3
MFSD12
0.12 0.06 0
-1000 0 1000
0.0016 0.22
BUB1
0.4 0.2 0
-1000 0 1000
0.045 0.6
ENSG00000258539
0.1 0.05 0
-1000 0 1000
0.00033 0.18
TRPC1
0.12 0.06 0
-1000 0 1000
0.00019 0.25
BRD9
0.3 0.15 0
-1000 0 1000
0.019 0.58
ADCY3
0.3 0.15 0
-1000 0 1000
0.0021 0.37
ZSCAN1
0.12 0.06 0
-1000 0 1000
0.00052 0.31
BTD
0.16 0.08 0
-1000 0 1000
0.0011 0.3

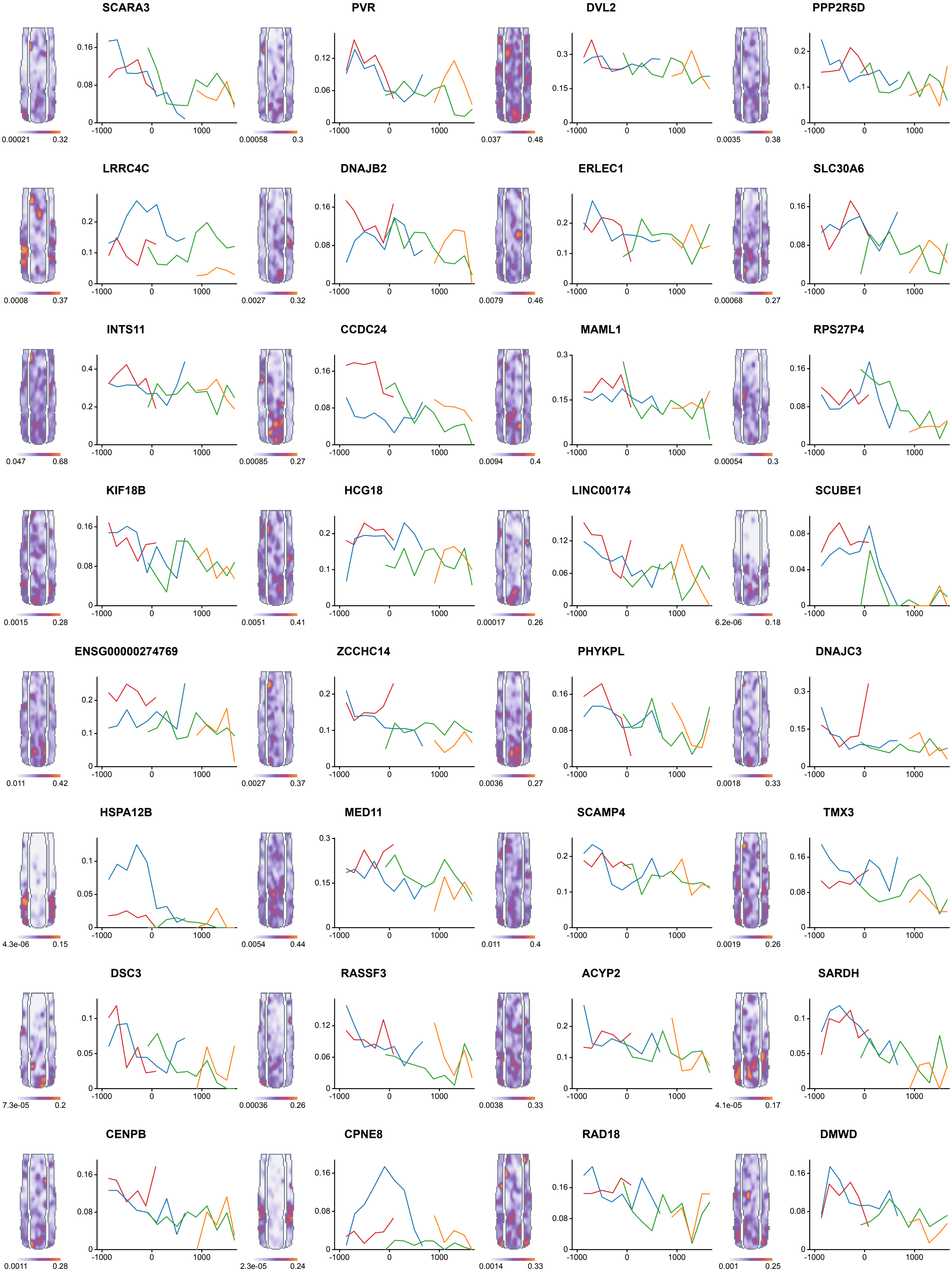

SCARA3
0.16 0.08 0
-1000 0 1000
0.00021 0.32
PVR
0.12 0.06 0
-1000 0 1000
0.00058 0.3
DVL2
0.3 0.15 0
-1000 0 1000
0.037 0.48
PPP2R5D
0.2 0.1 0
-1000 0 1000
0.0035 0.38
LRRC4C
0.2 0.1 0
-1000 0 1000
0.0008 0.37
DNAJB2
0.16 0.08 0
-1000 0 1000
0.0027 0.32
ERLEC1
0.2 0.1 0
-1000 0 1000
0.0079 0.46
SLC30A6
0.16 0.08 0
-1000 0 1000
0.00068 0.27
INTS11
0.4 0.2 0
-1000 0 1000
0.047 0.68
CCDC24
0.16 0.08 0
-1000 0 1000
0.00085 0.27
MAML1
0.3 0.15 0
-1000 0 1000
0.0094 0.4
RPS27P4
0.16 0.08 0
-1000 0 1000
0.00054 0.3
KIF18B
0.16 0.08 0
-1000 0 1000
0.0015 0.28
HCG18
0.2 0.1 0
-1000 0 1000
0.0051 0.41
LINC00174
0.12 0.06 0
-1000 0 1000
0.00017 0.26
SCUBE1
0.08 0.04 0
-1000 0 1000
6.2e-06 0.18
ENSG00000274769
0.2 0.1 0
-1000 0 1000
0.011 0.42
ZCCHC14
0.2 0.1 0
-1000 0 1000
0.0027 0.37
PHYKPL
0.16 0.08 0
-1000 0 1000
0.0036 0.27
DNAJC3
0.3 0.15 0
-1000 0 1000
0.0018 0.33
HSPA12B
0.1 0.05 0
-1000 0 1000
4.3e-06 0.15
MED11
0.3 0.15 0
-1000 0 1000
0.0054 0.44
SCAMP4
0.2 0.1 0
-1000 0 1000
0.011 0.4
TMX3
0.16 0.08 0
-1000 0 1000
0.0019 0.26
DSC3
0.1 0.05 0
-1000 0 1000
7.3e-05 0.2
RASSF3
0.12 0.06 0
-1000 0 1000
0.00036 0.26
ACYP2
0.2 0.1 0
-1000 0 1000
0.0038 0.33
SARDH
0.1 0.05 0
-1000 0 1000
4.1e-05 0.17
CENPB
0.16 0.08 0
-1000 0 1000
0.0011 0.28
CPNE8
0.16 0.08 0
-1000 0 1000
2.3e-05 0.24
RAD18
0.16 0.08 0
-1000 0 1000
0.0014 0.33
DMWD
0.16 0.08 0
-1000 0 1000
0.001 0.25

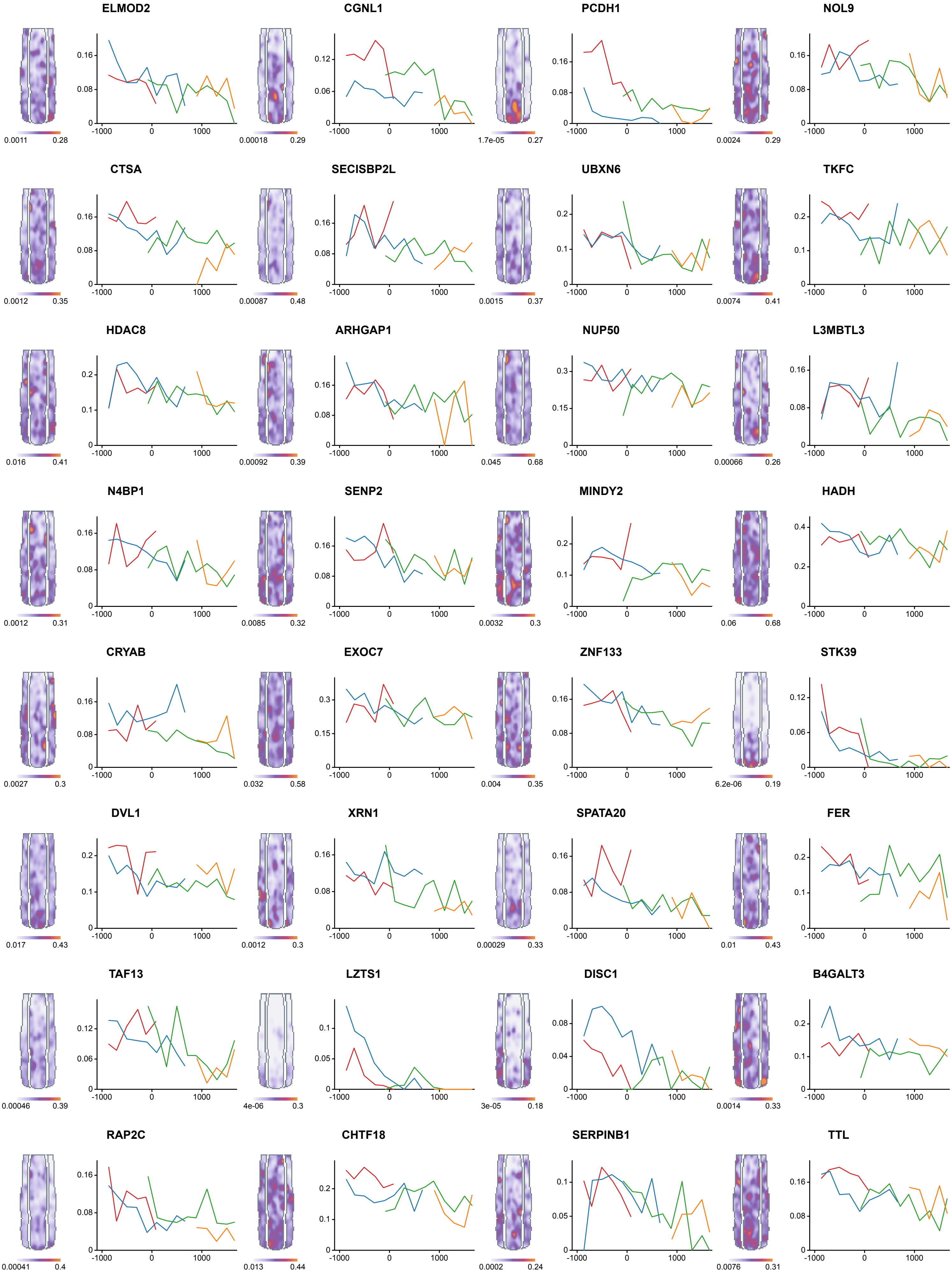

ELMOD2
0.16 0.08 0
-1000 0 1000
0.0011 0.28
CGNL1
0.12 0.06 0
-1000 0 1000
0.00018 0.29
PCDH1
0.16 0.08 0
-1000 0 1000
1.7e-05 0.27
NOL9
0.16 0.08 0
-1000 0 1000
0.0024 0.29
CTSA
0.16 0.08 0
-1000 0 1000
0.0012 0.35
SECISBP2L
0.16 0.08 0
-1000 0 1000
0.00087 0.48
UBXN6
0.2 0.1 0
-1000 0 1000
0.0015 0.37
TKFC
0.2 0.1 0
-1000 0 1000
0.0074 0.41
HDAC8
0.2 0.1 0
-1000 0 1000
0.016 0.41
ARHGAP1
0.16 0.08 0
-1000 0 1000
0.00092 0.39
NUP50
0.3 0.15 0
-1000 0 1000
0.045 0.68
L3MBTL3
0.16 0.08 0
-1000 0 1000
0.00066 0.26
N4BP1
0.16 0.08 0
-1000 0 1000
0.0012 0.31
SENP2
0.16 0.08 0
-1000 0 1000
0.0085 0.32
MINDY2
0.2 0.1 0
-1000 0 1000
0.0032 0.3
HADH
0.4 0.2 0
-1000 0 1000
0.06 0.68
CRYAB
0.16 0.08 0
-1000 0 1000
0.0027 0.3
EXOC7
0.3 0.15 0
-1000 0 1000
0.032 0.58
ZNF133
0.16 0.08 0
-1000 0 1000
0.004 0.35
STK39
0.12 0.06 0
-1000 0 1000
6.2e-06 0.19
DVL1
0.2 0.1 0
-1000 0 1000
0.017 0.43
XRN1
0.16 0.08 0
-1000 0 1000
0.0012 0.3
SPATA20
0.16 0.08 0
-1000 0 1000
0.00029 0.33
FER
0.2 0.1 0
-1000 0 1000
0.01 0.43
TAF13
0.12 0.06 0
-1000 0 1000
0.00046 0.39
LZTS1
0.1 0.05 0
-1000 0 1000
4e-06 0.3
DISC1
0.08 0.04 0
-1000 0 1000
3e-05 0.18
B4GALT3
0.2 0.1 0
-1000 0 1000
0.0014 0.33
RAP2C
0.16 0.08 0
-1000 0 1000
0.00041 0.4
CHTF18
0.2 0.1 0
-1000 0 1000
0.013 0.44
SERPINB1
0.1 0.05 0
-1000 0 1000
0.0002 0.24
TTL
0.16 0.08 0
-1000 0 1000
0.0076 0.31

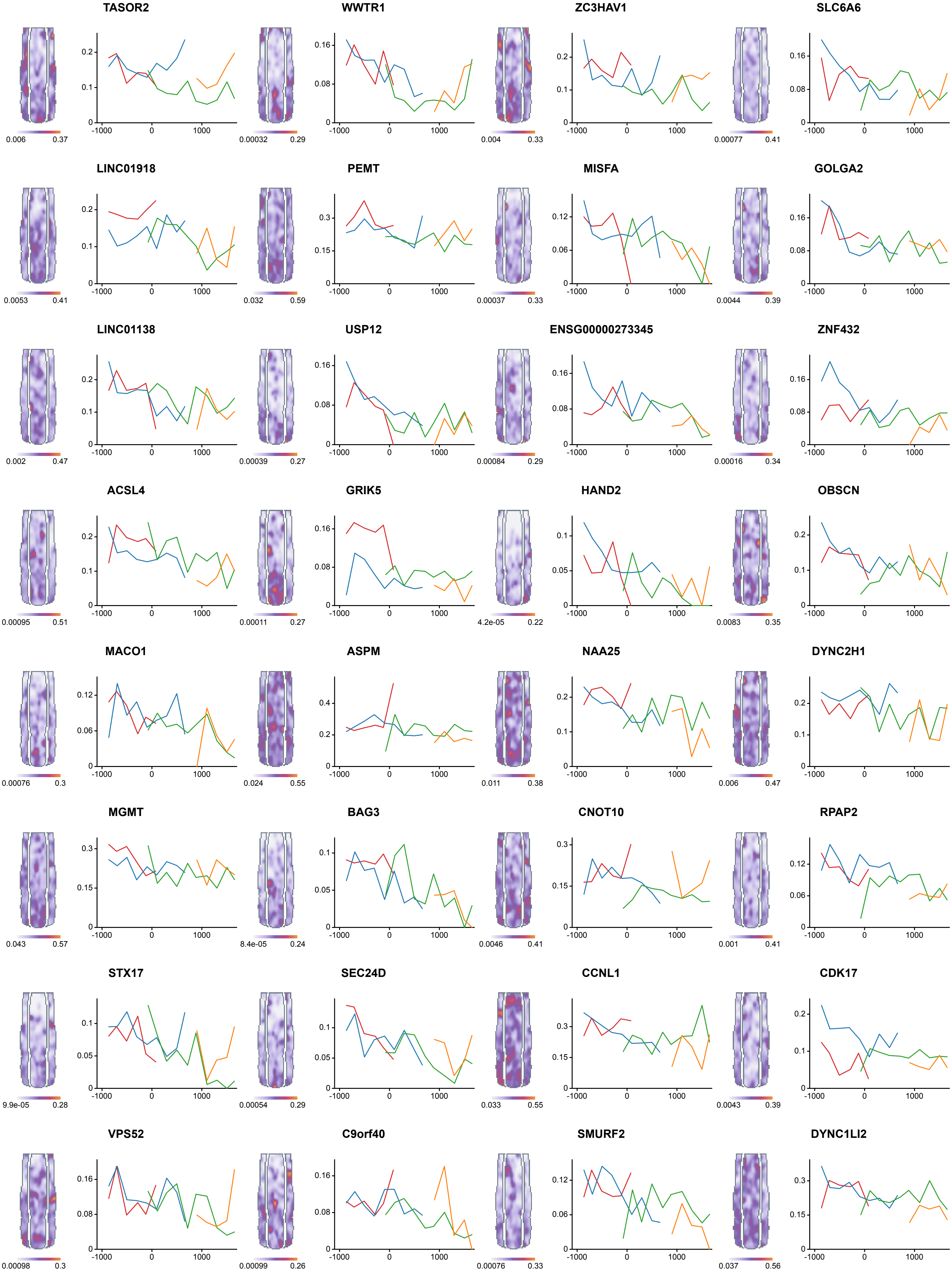

TASOR2
0.2 0.1 0
-1000 0 1000
0.006 0.37
WWTR1
0.16 0.08 0
-1000 0 1000
0.00032 0.29
ZC3HAV1
0.2 0.1 0
-1000 0 1000
0.004 0.33
SLC6A6
0.16 0.08 0
-1000 0 1000
0.00077 0.41
LINC01918
0.2 0.1 0
-1000 0 1000
0.0053 0.41
PEMT
0.3 0.15 0
-1000 0 1000
0.032 0.59
MISFA
0.12 0.06 0
-1000 0 1000
0.00037 0.33
GOLGA2
0.16 0.08 0
-1000 0 1000
0.0044 0.39
LINC01138
0.2 0.1 0
-1000 0 1000
0.002 0.47
USP12
0.16 0.08 0
-1000 0 1000
0.00039 0.27
ENSG00000273345
0.16 0.08 0
-1000 0 1000
0.00084 0.29
ZNF432
0.16 0.08 0
-1000 0 1000
0.00016 0.34
ACSL4
0.2 0.1 0
-1000 0 1000
0.00095 0.51
GRIK5
0.16 0.08 0
-1000 0 1000
0.00011 0.27
HAND2
0.1 0.05 0
-1000 0 1000
4.2e-05 0.22
OBSCN
0.2 0.1 0
-1000 0 1000
0.0083 0.35
MACO1
0.12 0.06 0
-1000 0 1000
0.00076 0.3
ASPM
0.4 0.2 0
-1000 0 1000
0.024 0.55
NAA25
0.2 0.1 0
-1000 0 1000
0.011 0.38
DYNC2H1
0.2 0.1 0
-1000 0 1000
0.006 0.47
MGMT
0.3 0.15 0
-1000 0 1000
0.043 0.57
BAG3
0.1 0.05 0
-1000 0 1000
8.4e-05 0.24
CNOT10
0.3 0.15 0
-1000 0 1000
0.0046 0.41
RPAP2
0.12 0.06 0
-1000 0 1000
0.001 0.41
STX17
0.1 0.05 0
-1000 0 1000
9.9e-05 0.28
SEC24D
0.1 0.05 0
-1000 0 1000
0.00054 0.29
CCNL1
0.3 0.15 0
-1000 0 1000
0.033 0.55
CDK17
0.2 0.1 0
-1000 0 1000
0.0043 0.39
VPS52
0.16 0.08 0
-1000 0 1000
0.00098 0.3
C9orf40
0.16 0.08 0
-1000 0 1000
0.00099 0.26
SMURF2
0.12 0.06 0
-1000 0 1000
0.00076 0.33
DYNC1LI2
0.3 0.15 0
-1000 0 1000
0.037 0.56

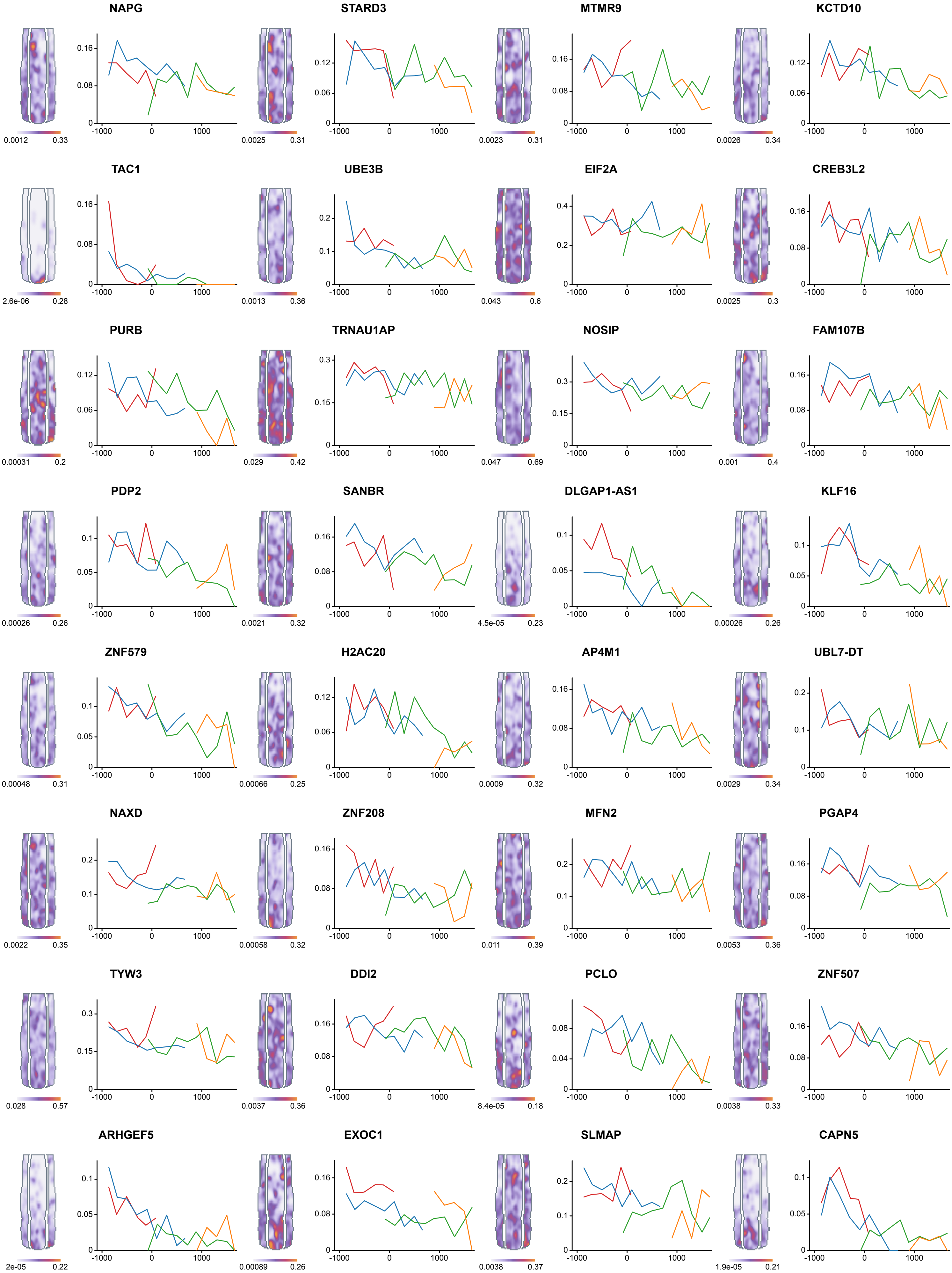

NAPG
0.16 0.08 0
-1000 0 1000
0.0012 0.33
STARD3
0.12 0.06 0
-1000 0 1000
0.0025 0.31
MTMR9
0.16 0.08 0
-1000 0 1000
0.0023 0.31
KCTD10
0.12 0.06 0
-1000 0 1000
0.0026 0.34
TAC1
0.16 0.08 0
-1000 0 1000
2.6e-06 0.28
UBE3B
0.2 0.1 0
-1000 0 1000
0.0013 0.36
EIF2A
0.4 0.2 0
-1000 0 1000
0.043 0.6
CREB3L2
0.16 0.08 0
-1000 0 1000
0.0025 0.3
PURB
0.12 0.06 0
-1000 0 1000
0.00031 0.2
TRNAU1AP
0.3 0.15 0
-1000 0 1000
0.029 0.42
NOSIP
0.3 0.15 0
-1000 0 1000
0.047 0.69
FAM107B
0.16 0.08 0
-1000 0 1000
0.001 0.4
PDP2
0.1 0.05 0
-1000 0 1000
0.00026 0.26
SANBR
0.16 0.08 0
-1000 0 1000
0.0021 0.32
DLGAP1-AS1
0.1 0.05 0
-1000 0 1000
4.5e-05 0.23
KLF16
0.1 0.05 0
-1000 0 1000
0.00026 0.26
ZNF579
0.1 0.05 0
-1000 0 1000
0.00048 0.31
H2AC20
0.12 0.06 0
-1000 0 1000
0.00066 0.25
AP4M1
0.16 0.08 0
-1000 0 1000
0.0009 0.32
UBL7-DT
0.2 0.1 0
-1000 0 1000
0.0029 0.34
NAXD
0.2 0.1 0
-1000 0 1000
0.0022 0.35
ZNF208
0.16 0.08 0
-1000 0 1000
0.00058 0.32
MFN2
0.2 0.1 0
-1000 0 1000
0.011 0.39
PGAP4
0.16 0.08 0
-1000 0 1000
0.0053 0.36
TYW3
0.3 0.15 0
-1000 0 1000
0.028 0.57
DDI2
0.16 0.08 0
-1000 0 1000
0.0037 0.36
PCLO
0.08 0.04 0
-1000 0 1000
8.4e-05 0.18
ZNF507
0.16 0.08 0
-1000 0 1000
0.0038 0.33
ARHGEF5
0.1 0.05 0
-1000 0 1000
2e-05 0.22
EXOC1
0.16 0.08 0
-1000 0 1000
0.00089 0.26
SLMAP
0.2 0.1 0
-1000 0 1000
0.0038 0.37
CAPN5
0.1 0.05 0
-1000 0 1000
1.9e-05 0.21

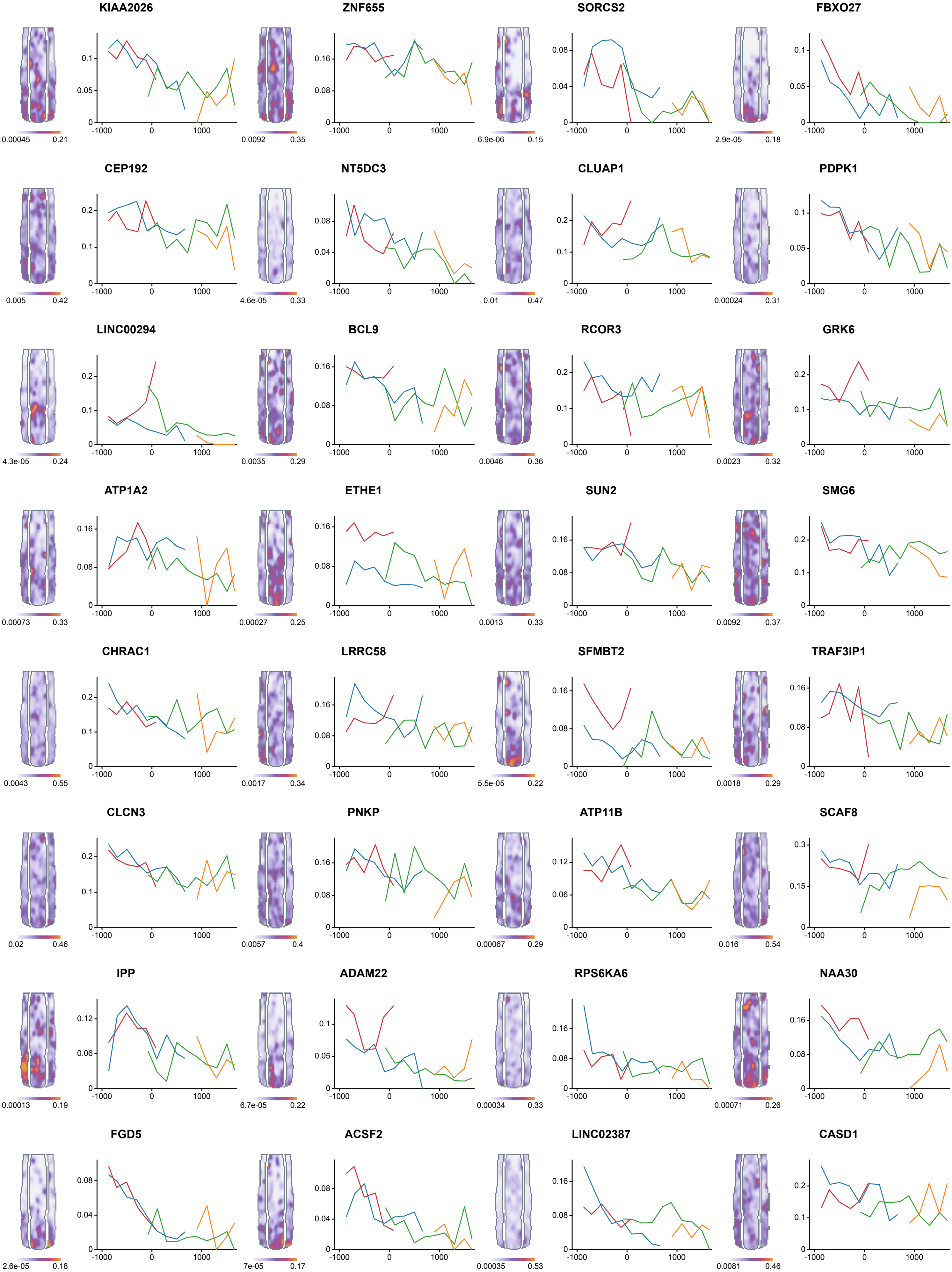

KIAA2026
0.1 0.05 0
-1000 0 1000
0.00045 0.21
ZNF655
0.16 0.08 0
-1000 0 1000
0.0092 0.35
SORCS2
0.08 0.04 0
-1000 0 1000
6.9e-06 0.15
FBXO27
0.1 0.05 0
-1000 0 1000
2.9e-05 0.18
CEP192
0.2 0.1 0
-1000 0 1000
0.005 0.42
NT5DC3
0.08 0.04 0
-1000 0 1000
4.6e-05 0.33
CLUAP1
0.2 0.1 0
-1000 0 1000
0.01 0.47
PDPK1
0.1 0.05 0
-1000 0 1000
0.00024 0.31
LINC00294
0.2 0.1 0
-1000 0 1000
4.3e-05 0.24
BCL9
0.16 0.08 0
-1000 0 1000
0.0035 0.29
RCOR3
0.2 0.1 0
-1000 0 1000
0.0046 0.36
GRK6
0.2 0.1 0
-1000 0 1000
0.0023 0.32
ATP1A2
0.16 0.08 0
-1000 0 1000
0.00073 0.33
ETHE1
0.16 0.08 0
-1000 0 1000
0.00027 0.25
SUN2
0.16 0.08 0
-1000 0 1000
0.0013 0.33
SMG6
0.2 0.1 0
-1000 0 1000
0.0092 0.37
CHRAC1
0.2 0.1 0
-1000 0 1000
0.0043 0.55
LRRC58
0.16 0.08 0
-1000 0 1000
0.0017 0.34
SFMBT2
0.16 0.08 0
-1000 0 1000
5.5e-05 0.22
TRAF3IP1
0.16 0.08 0
-1000 0 1000
0.0018 0.29
CLCN3
0.2 0.1 0
-1000 0 1000
0.02 0.46
PNKP
0.16 0.08 0
-1000 0 1000
0.0057 0.4
ATP11B
0.12 0.06 0
-1000 0 1000
0.00067 0.29
SCAF8
0.3 0.15 0
-1000 0 1000
0.016 0.54
IPP
0.12 0.06 0
-1000 0 1000
0.00013 0.19
ADAM22
0.1 0.05 0
-1000 0 1000
6.7e-05 0.22
RPS6KA6
0.16 0.08 0
-1000 0 1000
0.00034 0.33
NAA30
0.16 0.08 0
-1000 0 1000
0.00071 0.26
FGD5
0.08 0.04 0
-1000 0 1000
2.6e-05 0.18
ACSF2
0.08 0.04 0
-1000 0 1000
7e-05 0.17
LINC02387
0.16 0.08 0
-1000 0 1000
0.00035 0.53
CASD1
0.2 0.1 0
-1000 0 1000
0.0081 0.46

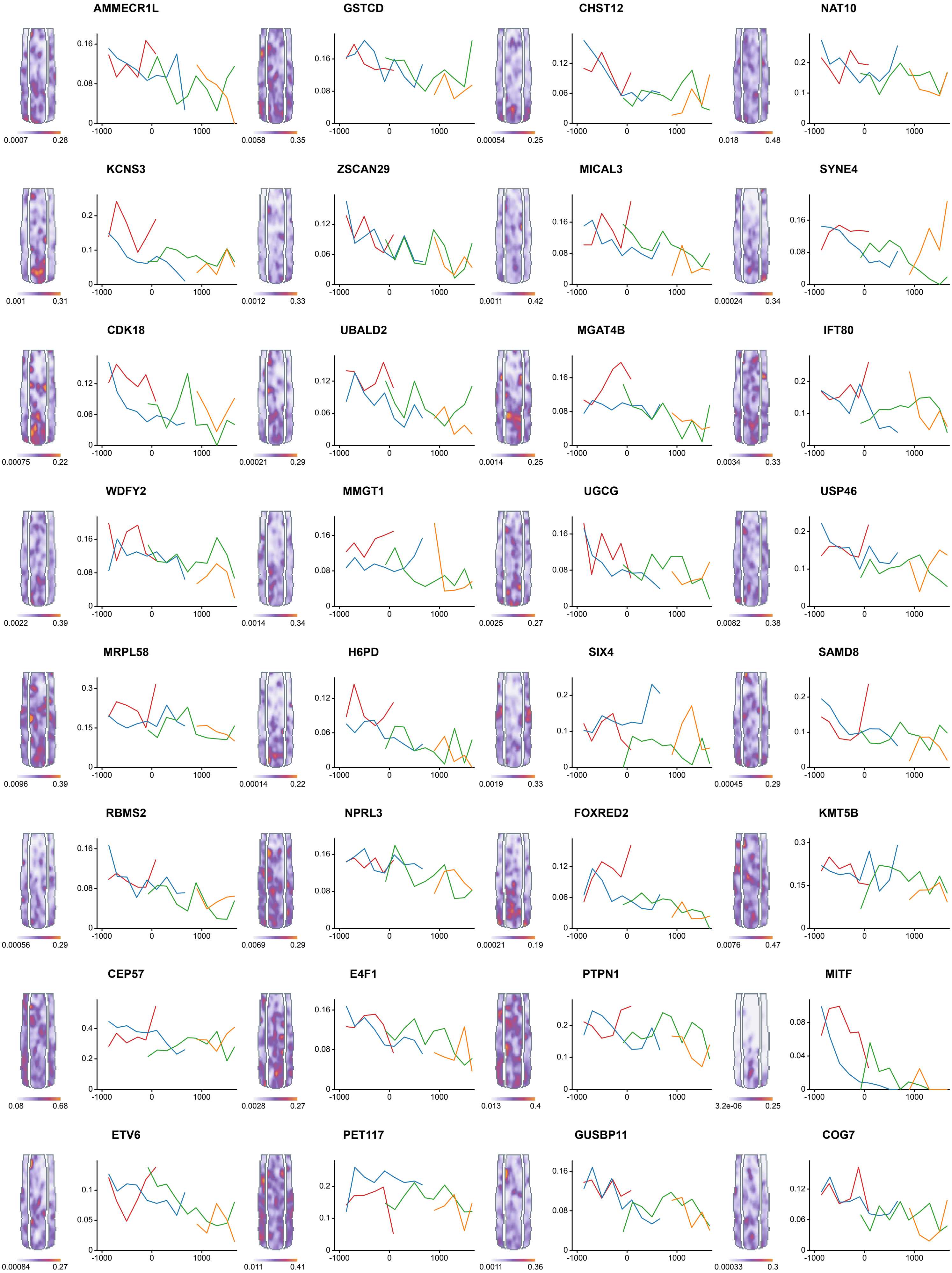

AMMECR1L
0.16 0.08 0
-1000 0 1000
0.0007 0.28
GSTCD
0.16 0.08 0
-1000 0 1000
0.0058 0.35
CHST12
0.12 0.06 0
-1000 0 1000
0.00054 0.25
NAT10
0.2 0.1 0
-1000 0 1000
0.018 0.48
KCNS3
0.2 0.1 0
-1000 0 1000
0.001 0.31
ZSCAN29
0.12 0.06 0
-1000 0 1000
0.0012 0.33
MICAL3
0.16 0.08 0
-1000 0 1000
0.0011 0.42
SYNE4
0.16 0.08 0
-1000 0 1000
0.00024 0.34
CDK18
0.12 0.06 0
-1000 0 1000
0.00075 0.22
UBALD2
0.12 0.06 0
-1000 0 1000
0.00021 0.29
MGAT4B
0.16 0.08 0
-1000 0 1000
0.0014 0.25
IFT80
0.2 0.1 0
-1000 0 1000
0.0034 0.33
WDFY2
0.16 0.08 0
-1000 0 1000
0.0022 0.39
MMGT1
0.16 0.08 0
-1000 0 1000
0.0014 0.34
UGCG
0.16 0.08 0
-1000 0 1000
0.0025 0.27
USP46
0.2 0.1 0
-1000 0 1000
0.0082 0.38
MRPL58
0.3 0.15 0
-1000 0 1000
0.0096 0.39
H6PD
0.12 0.06 0
-1000 0 1000
0.00014 0.22
SIX4
0.2 0.1 0
-1000 0 1000
0.0019 0.33
SAMD8
0.2 0.1 0
-1000 0 1000
0.00045 0.29
RBMS2
0.16 0.08 0
-1000 0 1000
0.00056 0.29
NPRL3
0.16 0.08 0
-1000 0 1000
0.0069 0.29
FOXRED2
0.12 0.06 0
-1000 0 1000
0.00021 0.19
KMT5B
0.3 0.15 0
-1000 0 1000
0.0076 0.47
CEP57
0.4 0.2 0
-1000 0 1000
0.08 0.68
E4F1
0.16 0.08 0
-1000 0 1000
0.0028 0.27
PTPN1
0.2 0.1 0
-1000 0 1000
0.013 0.4
MITF
0.08 0.04 0
-1000 0 1000
3.2e-06 0.25
ETV6
0.1 0.05 0
-1000 0 1000
0.00084 0.27
PET117
0.2 0.1 0
-1000 0 1000
0.011 0.41
GUSBP11
0.16 0.08 0
-1000 0 1000
0.0011 0.36
COG7
0.12 0.06 0
-1000 0 1000
0.00033 0.3

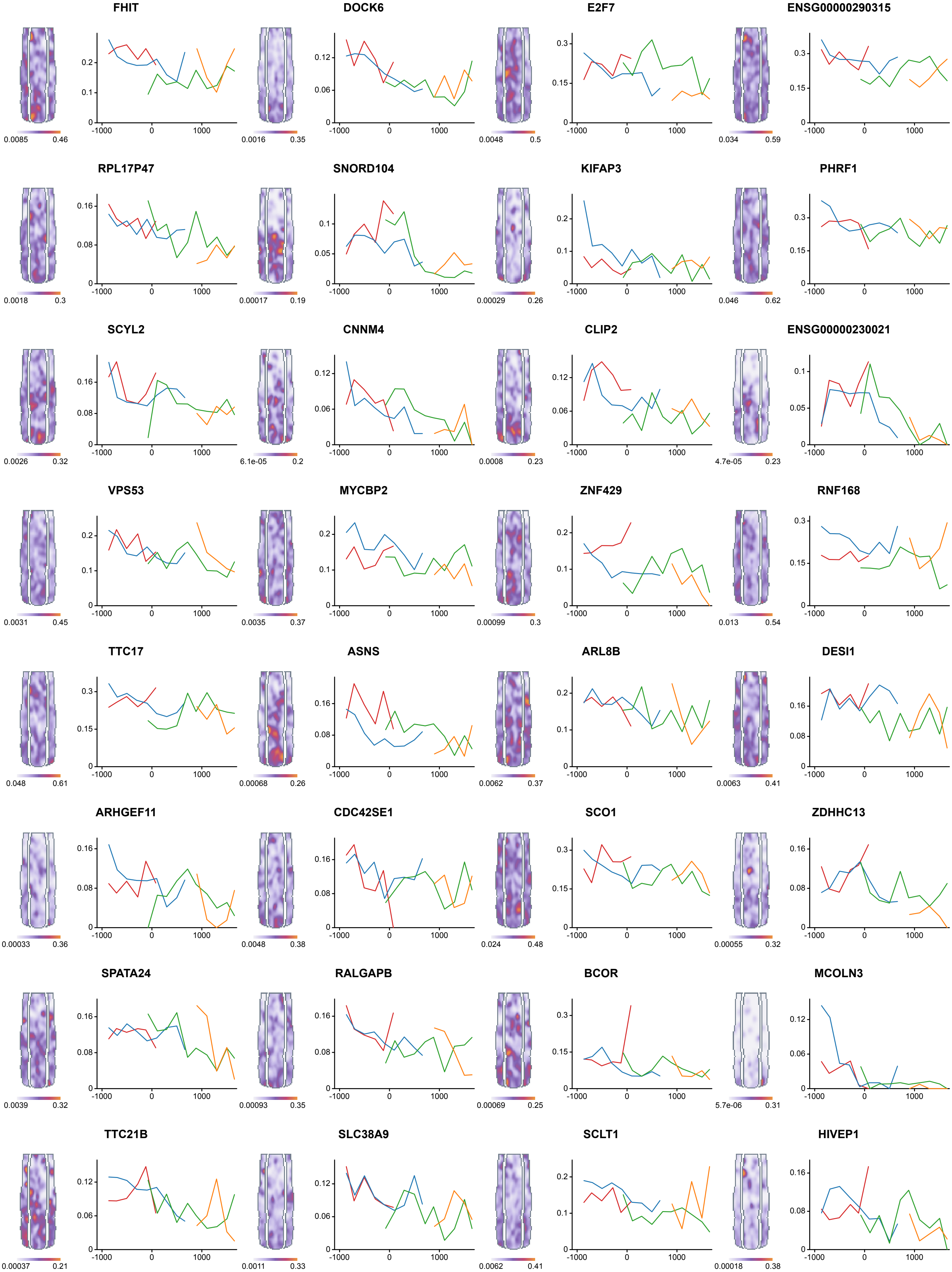

FHIT
0, 0.1, 0.2
-1000, 0, 1000
0.0085 0.46
DOCK6
0, 0.06, 0.12
-1000, 0, 1000
0.0016 0.35
E2F7
0, 0.15, 0.3
-1000, 0, 1000
0.0048 0.5
ENSG00000290315
0, 0.15, 0.3
-1000, 0, 1000
0.034 0.59
RPL17P47
0, 0.08, 0.16
-1000, 0, 1000
0.0018 0.3
SNORD104
0, 0.05, 0.1
-1000, 0, 1000
0.00017 0.19
KIFAP3
0, 0.1, 0.2
-1000, 0, 1000
0.00029 0.26
PHRF1
0, 0.15, 0.3
-1000, 0, 1000
0.046 0.62
SCYL2
0, 0.08, 0.16
-1000, 0, 1000
0.0026 0.32
CNNM4
0, 0.06, 0.12
-1000, 0, 1000
6.1e-05 0.2
CLIP2
0, 0.06, 0.12
-1000, 0, 1000
0.0008 0.23
ENSG00000230021
0, 0.05, 0.1
-1000, 0, 1000
4.7e-05 0.23
VPS53
0, 0.1, 0.2
-1000, 0, 1000
0.0031 0.45
MYCBP2
0, 0.1, 0.2
-1000, 0, 1000
0.0035 0.37
ZNF429
0, 0.1, 0.2
-1000, 0, 1000
0.00099 0.3
RNF168
0, 0.15, 0.3
-1000, 0, 1000
0.013 0.54
TTC17
0, 0.15, 0.3
-1000, 0, 1000
0.048 0.61
ASNS
0, 0.08, 0.16
-1000, 0, 1000
0.00068 0.26
ARL8B
0, 0.1, 0.2
-1000, 0, 1000
0.0062 0.37
DESI1
0, 0.08, 0.16
-1000, 0, 1000
0.0063 0.41
ARHGEF11
0, 0.08, 0.16
-1000, 0, 1000
0.00033 0.36
CDC42SE1
0, 0.08, 0.16
-1000, 0, 1000
0.0048 0.38
SCO1
0, 0.15, 0.3
-1000, 0, 1000
0.024 0.48
ZDHHC13
0, 0.08, 0.16
-1000, 0, 1000
0.00055 0.32
SPATA24
0, 0.08, 0.16
-1000, 0, 1000
0.0039 0.32
RALGAPB
0, 0.08, 0.16
-1000, 0, 1000
0.00093 0.35
BCOR
0, 0.15, 0.3
-1000, 0, 1000
0.00069 0.25
MCOLN3
0, 0.06, 0.12
-1000, 0, 1000
5.7e-06 0.31
TTC21B
0, 0.06, 0.12
-1000, 0, 1000
0.00037 0.21
SLC38A9
0, 0.06, 0.12
-1000, 0, 1000
0.0011 0.33
SCLT1
0, 0.1, 0.2
-1000, 0, 1000
0.0062 0.41
HIVEP1
0, 0.08, 0.16
-1000, 0, 1000
0.00018 0.38

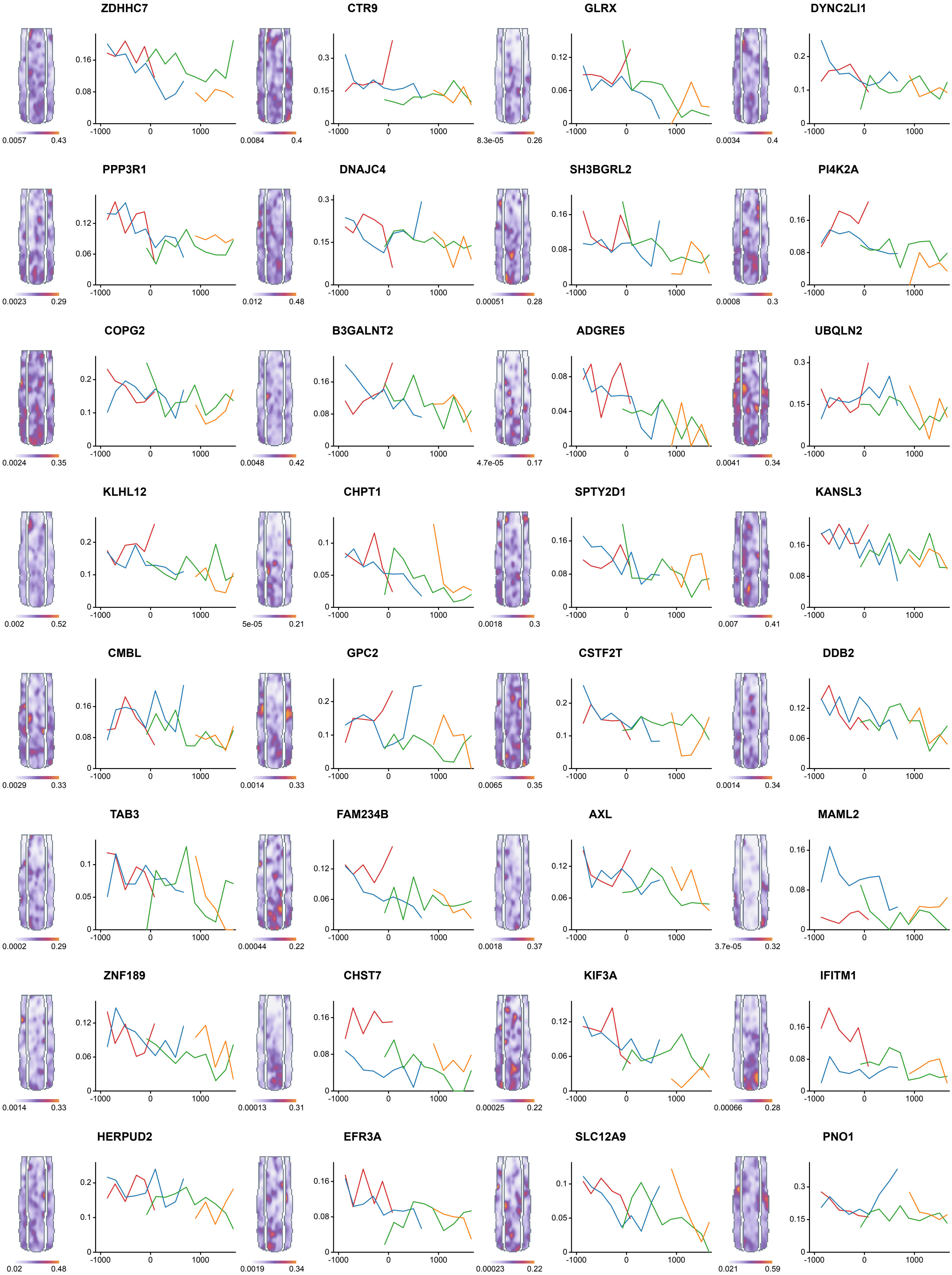

ZDHHC7
0.16 0.08 0
-1000 0 1000
0.0057 0.43
CTR9
0.3 0.15 0
-1000 0 1000
0.0084 0.4
GLRX
0.12 0.06 0
-1000 0 1000
8.3e-05 0.26
DYNC2LI1
0.2 0.1 0
-1000 0 1000
0.0034 0.4
PPP3R1
0.12 0.06 0
-1000 0 1000
0.0023 0.29
DNAJC4
0.3 0.15 0
-1000 0 1000
0.012 0.48
SH3BGRL2
0.16 0.08 0
-1000 0 1000
0.00051 0.28
PI4K2A
0.16 0.08 0
-1000 0 1000
0.0008 0.3
COPG2
0.2 0.1 0
-1000 0 1000
0.0024 0.35
B3GALNT2
0.16 0.08 0
-1000 0 1000
0.0048 0.42
ADGRE5
0.08 0.04 0
-1000 0 1000
4.7e-05 0.17
UBQLN2
0.3 0.15 0
-1000 0 1000
0.0041 0.34
KLHL12
0.2 0.1 0
-1000 0 1000
0.002 0.52
CHPT1
0.1 0.05 0
-1000 0 1000
5e-05 0.21
SPTY2D1
0.16 0.08 0
-1000 0 1000
0.0018 0.3
KANSL3
0.16 0.08 0
-1000 0 1000
0.007 0.41
CMBL
0.16 0.08 0
-1000 0 1000
0.0029 0.33
GPC2
0.2 0.1 0
-1000 0 1000
0.0014 0.33
CSTF2T
0.2 0.1 0
-1000 0 1000
0.0065 0.35
DDB2
0.12 0.06 0
-1000 0 1000
0.0014 0.34
TAB3
0.1 0.05 0
-1000 0 1000
0.0002 0.29
FAM234B
0.12 0.06 0
-1000 0 1000
0.00044 0.22
AXL
0.12 0.06 0
-1000 0 1000
0.0018 0.37
MAML2
0.16 0.08 0
-1000 0 1000
3.7e-05 0.32
ZNF189
0.12 0.06 0
-1000 0 1000
0.0014 0.33
CHST7
0.16 0.08 0
-1000 0 1000
0.00013 0.31
KIF3A
0.12 0.06 0
-1000 0 1000
0.00025 0.22
IFITM1
0.16 0.08 0
-1000 0 1000
0.00066 0.28
HERPUD2
0.2 0.1 0
-1000 0 1000
0.02 0.48
EFR3A
0.16 0.08 0
-1000 0 1000
0.0019 0.34
SLC12A9
0.1 0.05 0
-1000 0 1000
0.00023 0.22
PNO1
0.3 0.15 0
-1000 0 1000
0.021 0.59

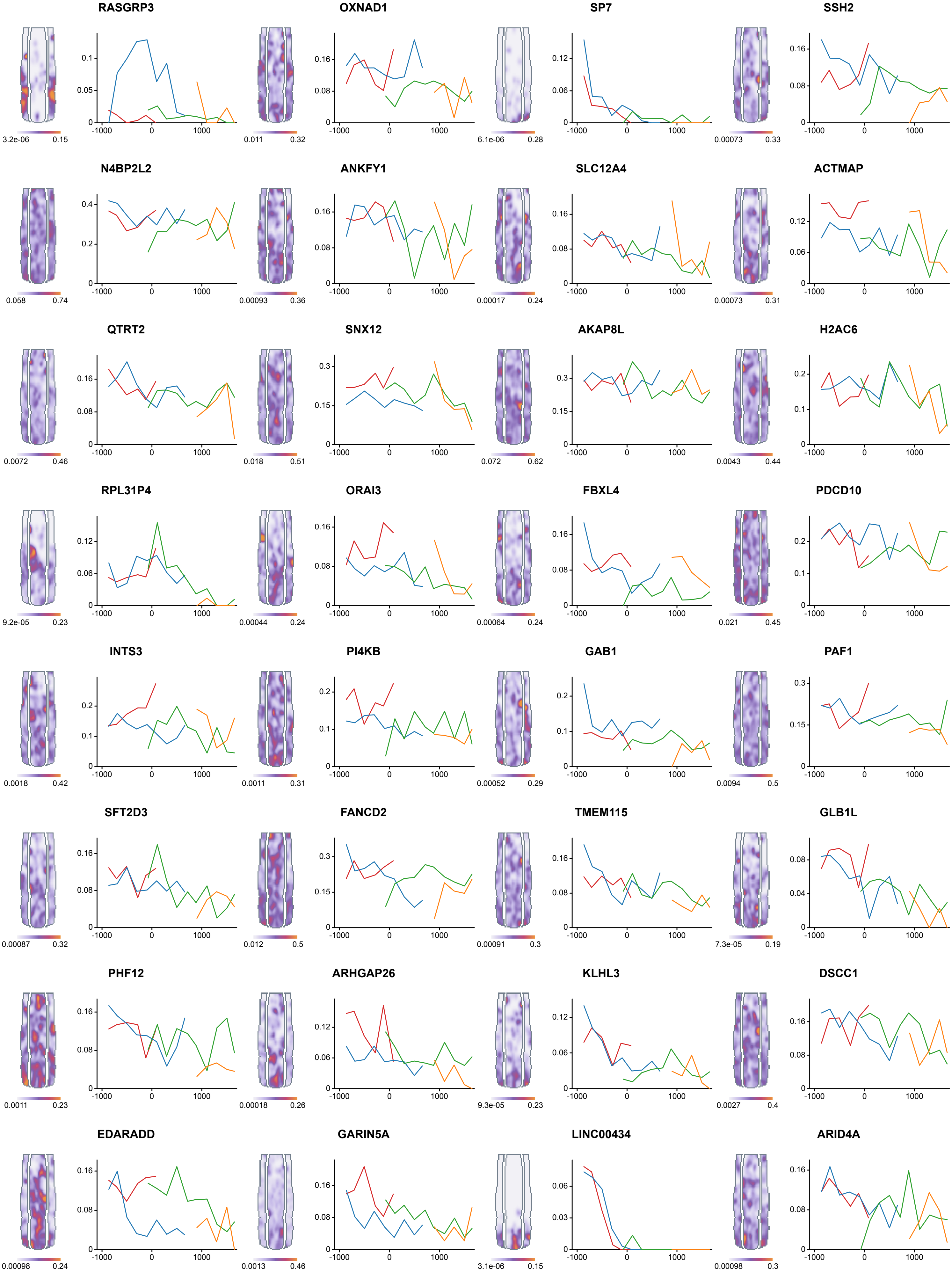

RASGRP3
0.1
0.05
0
-1000 0 1000
3.2e-06 0.15

OXNAD1
0.16
0.08
0
-1000 0 1000
0.011 0.32

SP7
0.12
0.06
0
-1000 0 1000
6.1e-06 0.28

SSH2
0.16
0.08
0
-1000 0 1000
0.00073 0.33

N4BP2L2
0.4
0.2
0
-1000 0 1000
0.058 0.74

ANKFY1
0.16
0.08
0
-1000 0 1000
0.00093 0.36

SLC12A4
0.16
0.08
0
-1000 0 1000
0.00017 0.24

ACTMAP
0.12
0.06
0
-1000 0 1000
0.00073 0.31

QTRT2
0.16
0.08
0
-1000 0 1000
0.0072 0.46

SNX12
0.3
0.15
0
-1000 0 1000
0.018 0.51

AKAP8L
0.3
0.15
0
-1000 0 1000
0.072 0.62

H2AC6
0.2
0.1
0
-1000 0 1000
0.0043 0.44

RPL31P4
0.12
0.06
0
-1000 0 1000
9.2e-05 0.23

ORAI3
0.16
0.08
0
-1000 0 1000
0.00044 0.24

FBXL4
0.16
0.08
0
-1000 0 1000
0.00064 0.24

PDCD10
0.2
0.1
0
-1000 0 1000
0.021 0.45

INTS3
0.2
0.1
0
-1000 0 1000
0.0018 0.42

PI4KB
0.2
0.1
0
-1000 0 1000
0.0011 0.31

GAB1
0.2
0.1
0
-1000 0 1000
0.00052 0.29

PAF1
0.3
0.15
0
-1000 0 1000
0.0094 0.5

SFT2D3
0.16
0.08
0
-1000 0 1000
0.00087 0.32

FANCD2
0.3
0.15
0
-1000 0 1000
0.012 0.5

TMEM115
0.16
0.08
0
-1000 0 1000
0.00091 0.3

GLB1L
0.08
0.04
0
-1000 0 1000
7.3e-05 0.19

PHF12
0.16
0.08
0
-1000 0 1000
0.0011 0.23

ARHGAP26
0.12
0.06
0
-1000 0 1000
0.00018 0.26

KLHL3
0.12
0.06
0
-1000 0 1000
9.3e-05 0.23

DSCC1
0.16
0.08
0
-1000 0 1000
0.0027 0.4

EDARADD
0.16
0.08
0
-1000 0 1000
0.00098 0.24

GARIN5A
0.16
0.08
0
-1000 0 1000
0.0013 0.46

LINC00434
0.06
0.03
0
-1000 0 1000
3.1e-06 0.15

ARID4A
0.16
0.08
0
-1000 0 1000
0.00098 0.3

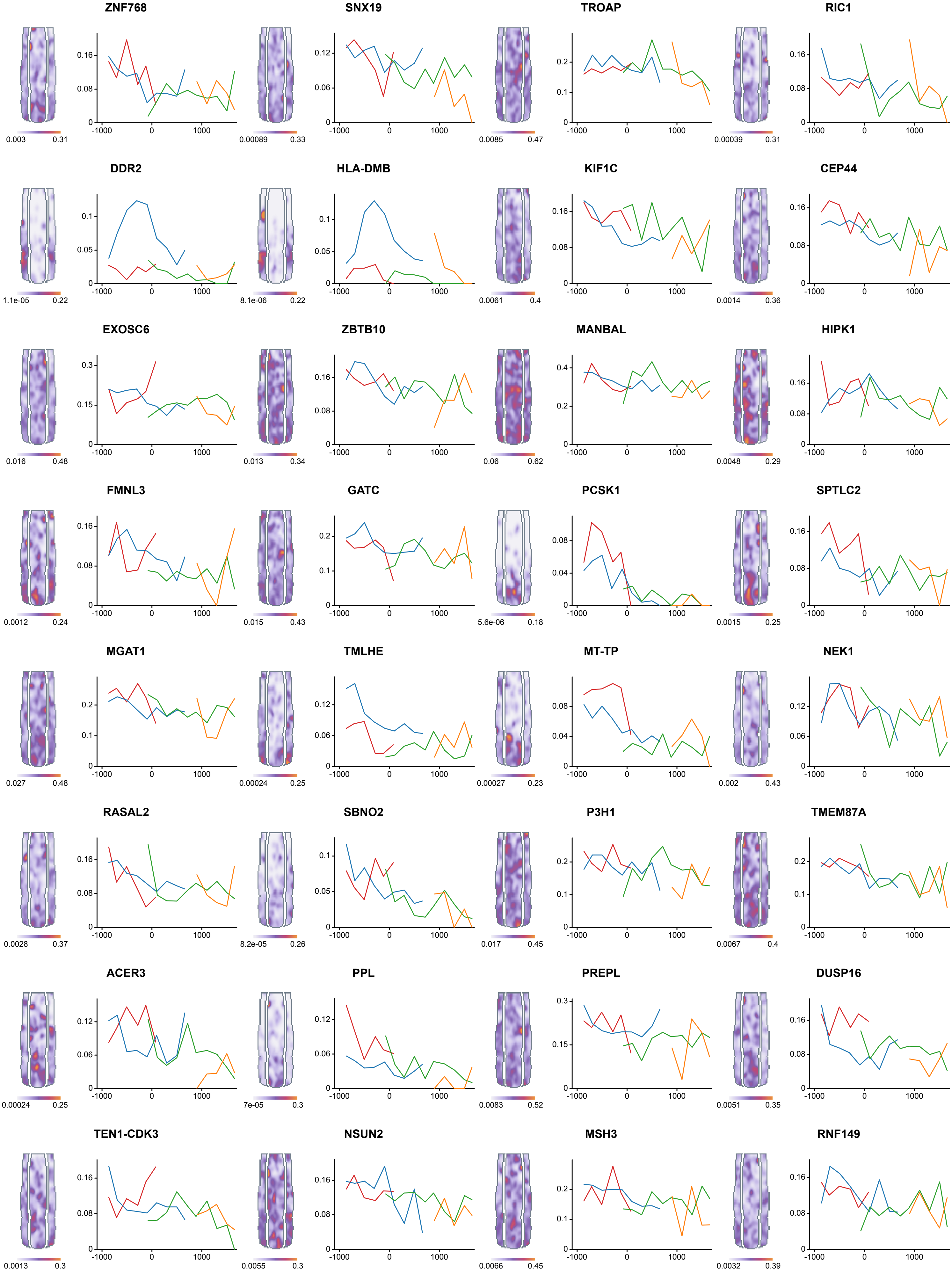

ZNF768
0.16
0.08
0
-1000
0
1000
0.003
0.31
SNX19
0.12
0.06
0
-1000
0
1000
0.00089
0.33
TROAP
0.2
0.1
0
-1000
0
1000
0.0085
0.47
RIC1
0.16
0.08
0
-1000
0
1000
0.00039
0.31
DDR2
0.1
0.05
0
-1000
0
1000
1.1e-05
0.22
HLA-DMB
0.1
0.05
0
-1000
0
1000
8.1e-06
0.22
KIF1C
0.16
0.08
0
-1000
0
1000
0.0061
0.4
CEP44
0.16
0.08
0
-1000
0
1000
0.0014
0.36
EXOSC6
0.3
0.15
0
-1000
0
1000
0.016
0.48
ZBTB10
0.16
0.08
0
-1000
0
1000
0.013
0.34
MANBAL
0.4
0.2
0
-1000
0
1000
0.06
0.62
HIPK1
0.16
0.08
0
-1000
0
1000
0.0048
0.29
FMNL3
0.16
0.08
0
-1000
0
1000
0.0012
0.24
GATC
0.2
0.1
0
-1000
0
1000
0.015
0.43
PCSK1
0.08
0.04
0
-1000
0
1000
5.6e-06
0.18
SPTLC2
0.16
0.08
0
-1000
0
1000
0.0015
0.25
MGAT1
0.2
0.1
0
-1000
0
1000
0.027
0.48
TMLHE
0.12
0.06
0
-1000
0
1000
0.00024
0.25
MT-TP
0.08
0.04
0
-1000
0
1000
0.00027
0.23
NEK1
0.12
0.06
0
-1000
0
1000
0.002
0.43
RASAL2
0.16
0.08
0
-1000
0
1000
0.0028
0.37
SBNO2
0.1
0.05
0
-1000
0
1000
8.2e-05
0.26
P3H1
0.2
0.1
0
-1000
0
1000
0.017
0.45
TMEM87A
0.2
0.1
0
-1000
0
1000
0.0067
0.4
ACER3
0.12
0.06
0
-1000
0
1000
0.00024
0.25
PPL
0.12
0.06
0
-1000
0
1000
7e-05
0.3
PREPL
0.3
0.15
0
-1000
0
1000
0.0083
0.52
DUSP16
0.16
0.08
0
-1000
0
1000
0.0051
0.35
TEN1-CDK3
0.16
0.08
0
-1000
0
1000
0.0013
0.3
NSUN2
0.16
0.08
0
-1000
0
1000
0.0055
0.3
MSH3
0.2
0.1
0
-1000
0
1000
0.0066
0.45
RNF149
0.16
0.08
0
-1000
0
1000
0.0032
0.39

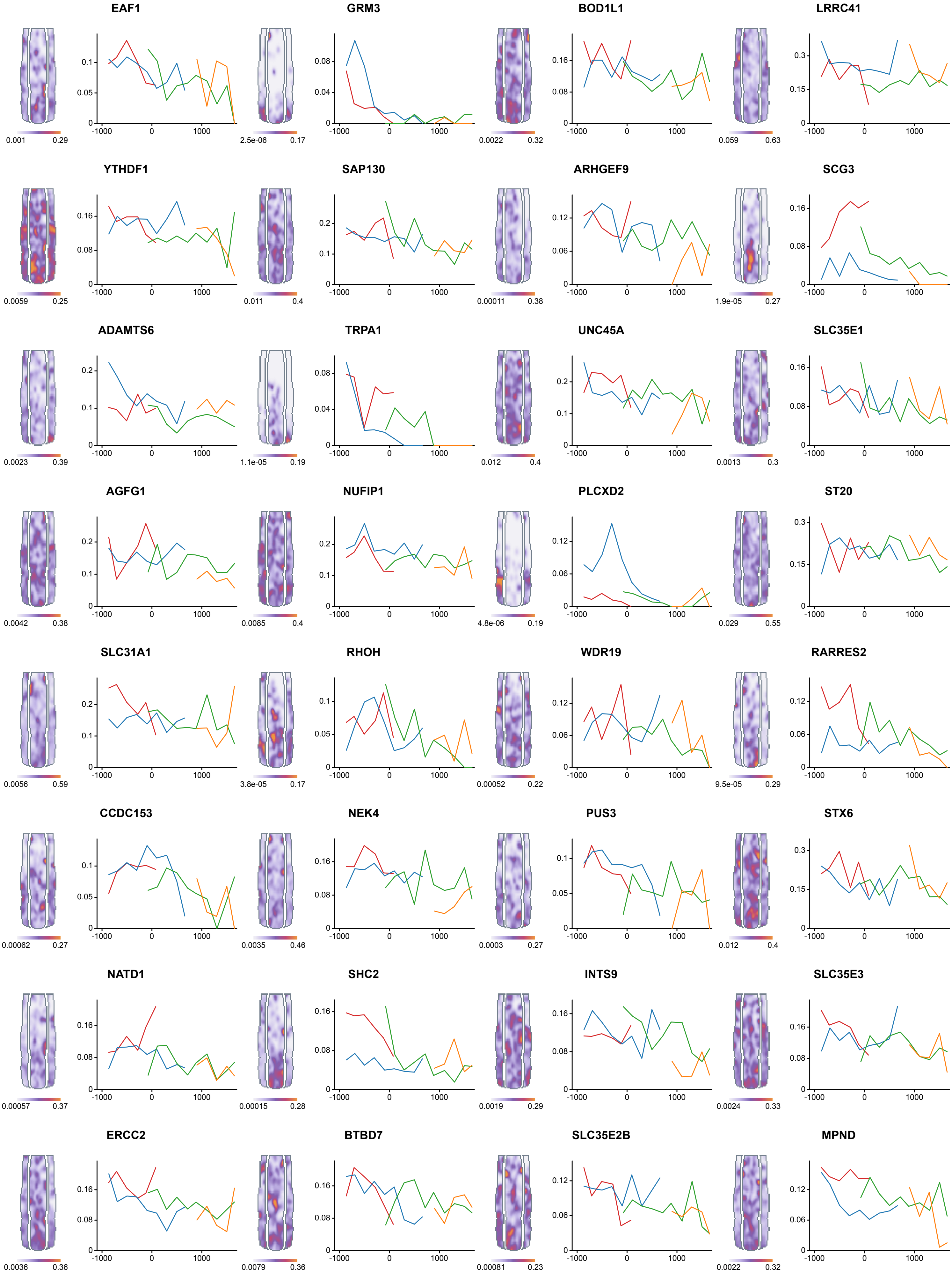


EAF1
0.1 0.05 0
-1000 0 1000
0.001 0.29
GRM3
0.08 0.04 0
-1000 0 1000
2.5e-06 0.17
BOD1L1
0.16 0.08 0
-1000 0 1000
0.0022 0.32
LRRC41
0.3 0.15 0
-1000 0 1000
0.059 0.63
YTHDF1
0.16 0.08 0
-1000 0 1000
0.0059 0.25
SAP130
0.2 0.1 0
-1000 0 1000
0.011 0.4
ARHGEF9
0.12 0.06 0
-1000 0 1000
0.00011 0.38
SCG3
0.16 0.08 0
-1000 0 1000
1.9e-05 0.27
ADAMTS6
0.2 0.1 0
-1000 0 1000
0.0023 0.39
TRPA1
0.08 0.04 0
-1000 0 1000
1.1e-05 0.19
UNC45A
0.2 0.1 0
-1000 0 1000
0.012 0.4
SLC35E1
0.16 0.08 0
-1000 0 1000
0.0013 0.3
AGFG1
0.2 0.1 0
-1000 0 1000
0.0042 0.38
NUFIP1
0.2 0.1 0
-1000 0 1000
0.0085 0.4
PLCXD2
0.12 0.06 0
-1000 0 1000
4.8e-06 0.19
ST20
0.3 0.15 0
-1000 0 1000
0.029 0.55
SLC31A1
0.2 0.1 0
-1000 0 1000
0.0056 0.59
RHOH
0.1 0.05 0
-1000 0 1000
3.8e-05 0.17
WDR19
0.12 0.06 0
-1000 0 1000
0.00052 0.22
RARRES2
0.12 0.06 0
-1000 0 1000
9.5e-05 0.29
CCDC153
0.1 0.05 0
-1000 0 1000
0.00062 0.27
NEK4
0.16 0.08 0
-1000 0 1000
0.0035 0.46
PUS3
0.1 0.05 0
-1000 0 1000
0.0003 0.27
STX6
0.3 0.15 0
-1000 0 1000
0.012 0.4
NATD1
0.16 0.08 0
-1000 0 1000
0.00057 0.37
SHC2
0.16 0.08 0
-1000 0 1000
0.00015 0.28
INTS9
0.16 0.08 0
-1000 0 1000
0.0019 0.29
SLC35E3
0.16 0.08 0
-1000 0 1000
0.0024 0.33
ERCC2
0.16 0.08 0
-1000 0 1000
0.0036 0.36
BTBD7
0.16 0.08 0
-1000 0 1000
0.0079 0.36
SLC35E2B
0.12 0.06 0
-1000 0 1000
0.00081 0.23
MPND
0.12 0.06 0
-1000 0 1000
0.0022 0.32

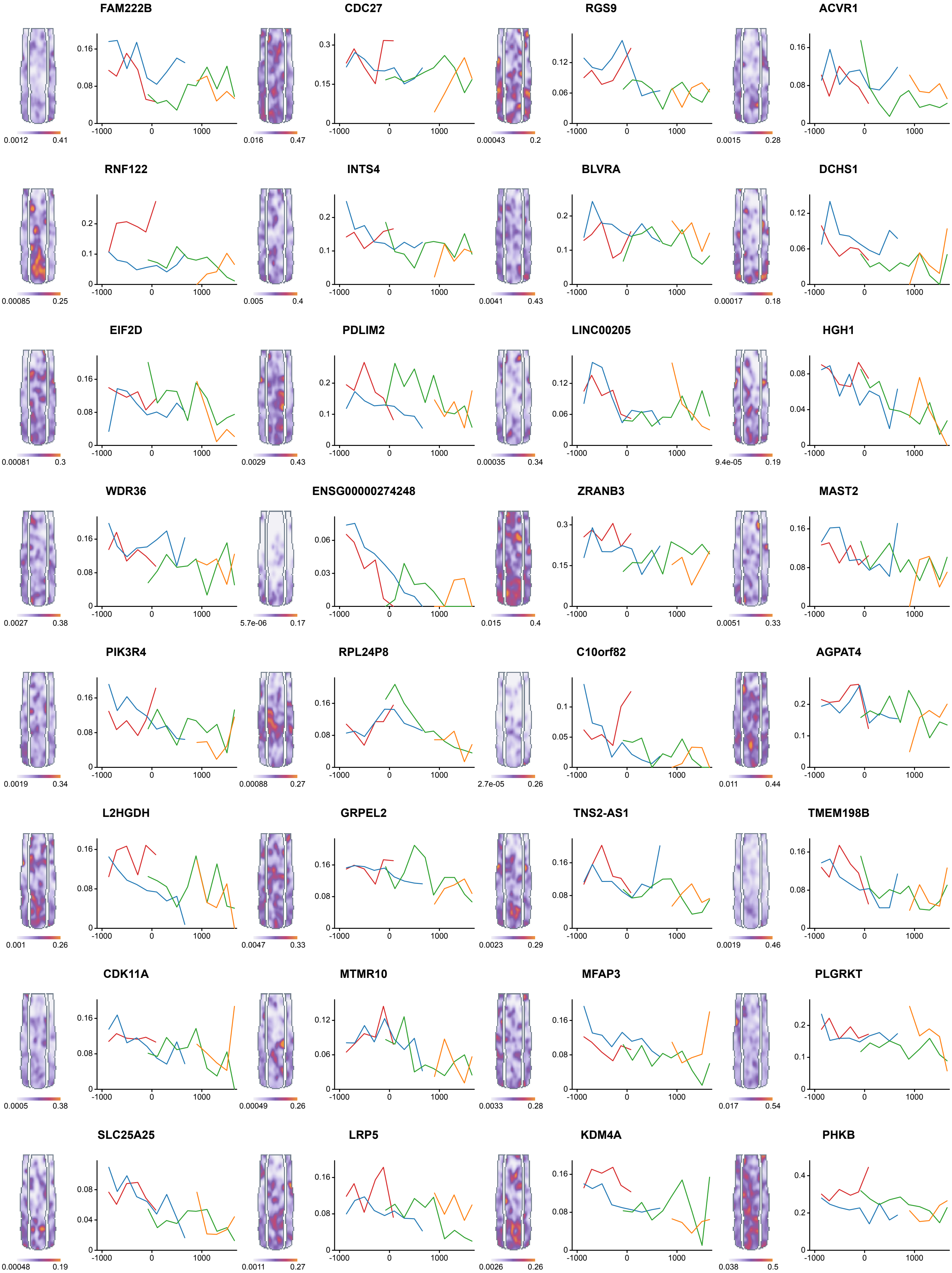

FAM222B
0.16 0.08 0
-1000 0 1000
0.0012 0.41
CDC27
0.3 0.15 0
-1000 0 1000
0.016 0.47
RGS9
0.12 0.06 0
-1000 0 1000
0.00043 0.2
ACVR1
0.16 0.08 0
-1000 0 1000
0.0015 0.28
RNF122
0.2 0.1 0
-1000 0 1000
0.00085 0.25
INTS4
0.2 0.1 0
-1000 0 1000
0.005 0.4
BLVRA
0.2 0.1 0
-1000 0 1000
0.0041 0.43
DCHS1
0.12 0.06 0
-1000 0 1000
0.00017 0.18
EIF2D
0.16 0.08 0
-1000 0 1000
0.00081 0.3
PDLIM2
0.2 0.1 0
-1000 0 1000
0.0029 0.43
LINC00205
0.12 0.06 0
-1000 0 1000
0.00035 0.34
HGH1
0.08 0.04 0
-1000 0 1000
9.4e-05 0.19
WDR36
0.16 0.08 0
-1000 0 1000
0.0027 0.38
ENSG00000274248
0.06 0.03 0
-1000 0 1000
5.7e-06 0.17
ZRANB3
0.3 0.15 0
-1000 0 1000
0.015 0.4
MAST2
0.16 0.08 0
-1000 0 1000
0.0051 0.33
PIK3R4
0.16 0.08 0
-1000 0 1000
0.0019 0.34
RPL24P8
0.16 0.08 0
-1000 0 1000
0.00088 0.27
C10orf82
0.1 0.05 0
-1000 0 1000
2.7e-05 0.26
AGPAT4
0.2 0.1 0
-1000 0 1000
0.011 0.44
L2HGDH
0.16 0.08 0
-1000 0 1000
0.001 0.26
GRPEL2
0.16 0.08 0
-1000 0 1000
0.0047 0.33
TNS2-AS1
0.16 0.08 0
-1000 0 1000
0.0023 0.29
TMEM198B
0.16 0.08 0
-1000 0 1000
0.0019 0.46
CDK11A
0.16 0.08 0
-1000 0 1000
0.0005 0.38
MTMR10
0.12 0.06 0
-1000 0 1000
0.00049 0.26
MFAP3
0.16 0.08 0
-1000 0 1000
0.0033 0.28
PLGRKT
0.2 0.1 0
-1000 0 1000
0.017 0.54
SLC25A25
0.08 0.04 0
-1000 0 1000
0.00048 0.19
LRP5
0.16 0.08 0
-1000 0 1000
0.0011 0.27
KDM4A
0.16 0.08 0
-1000 0 1000
0.0026 0.26
PHKB
0.4 0.2 0
-1000 0 1000
0.038 0.5

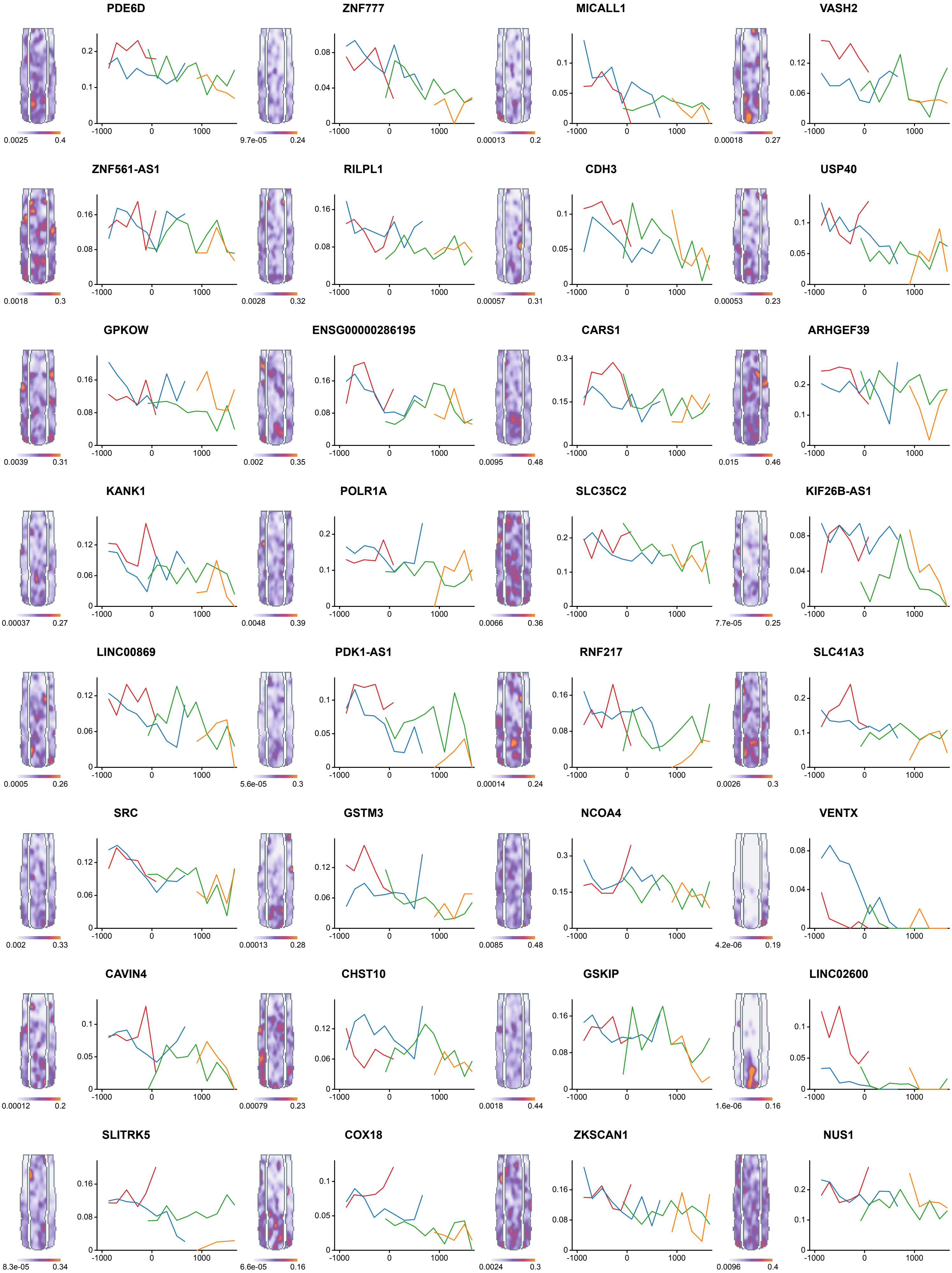

PDE6D
0.2 0.1 0
-1000 0 1000
0.0025 0.4
ZNF777
0.08 0.04 0
-1000 0 1000
9.7e-05 0.24
MICALL1
0.1 0.05 0
-1000 0 1000
0.00013 0.2
VASH2
0.12 0.06 0
-1000 0 1000
0.00018 0.27
ZNF561-AS1
0.16 0.08 0
-1000 0 1000
0.0018 0.3
RILPL1
0.16 0.08 0
-1000 0 1000
0.0028 0.32
CDH3
0.1 0.05 0
-1000 0 1000
0.00057 0.31
USP40
0.1 0.05 0
-1000 0 1000
0.00053 0.23
GPKOW
0.16 0.08 0
-1000 0 1000
0.0039 0.31
ENSG00000286195
0.16 0.08 0
-1000 0 1000
0.002 0.35
CARS1
0.3 0.15 0
-1000 0 1000
0.0095 0.48
ARHGEF39
0.2 0.1 0
-1000 0 1000
0.015 0.46
KANK1
0.12 0.06 0
-1000 0 1000
0.00037 0.27
POLR1A
0.2 0.1 0
-1000 0 1000
0.0048 0.39
SLC35C2
0.2 0.1 0
-1000 0 1000
0.0066 0.36
KIF26B-AS1
0.08 0.04 0
-1000 0 1000
7.7e-05 0.25
LINC00869
0.12 0.06 0
-1000 0 1000
0.0005 0.26
PDK1-AS1
0.1 0.05 0
-1000 0 1000
5.6e-05 0.3
RNF217
0.16 0.08 0
-1000 0 1000
0.00014 0.24
SLC41A3
0.2 0.1 0
-1000 0 1000
0.0026 0.3
SRC
0.12 0.06 0
-1000 0 1000
0.002 0.33
GSTM3
0.12 0.06 0
-1000 0 1000
0.00013 0.28
NCOA4
0.3 0.15 0
-1000 0 1000
0.0085 0.48
VENTX
0.08 0.04 0
-1000 0 1000
4.2e-06 0.19
CAVIN4
0.1 0.05 0
-1000 0 1000
0.00012 0.2
CHST10
0.12 0.06 0
-1000 0 1000
0.00079 0.23
GSKIP
0.16 0.08 0
-1000 0 1000
0.0018 0.44
LINC02600
0.1 0.05 0
-1000 0 1000
1.6e-06 0.16
SLITRK5
0.16 0.08 0
-1000 0 1000
8.3e-05 0.34
COX18
0.1 0.05 0
-1000 0 1000
6.6e-05 0.16
ZKSCAN1
0.16 0.08 0
-1000 0 1000
0.0024 0.3
NUS1
0.2 0.1 0
-1000 0 1000
0.0096 0.4

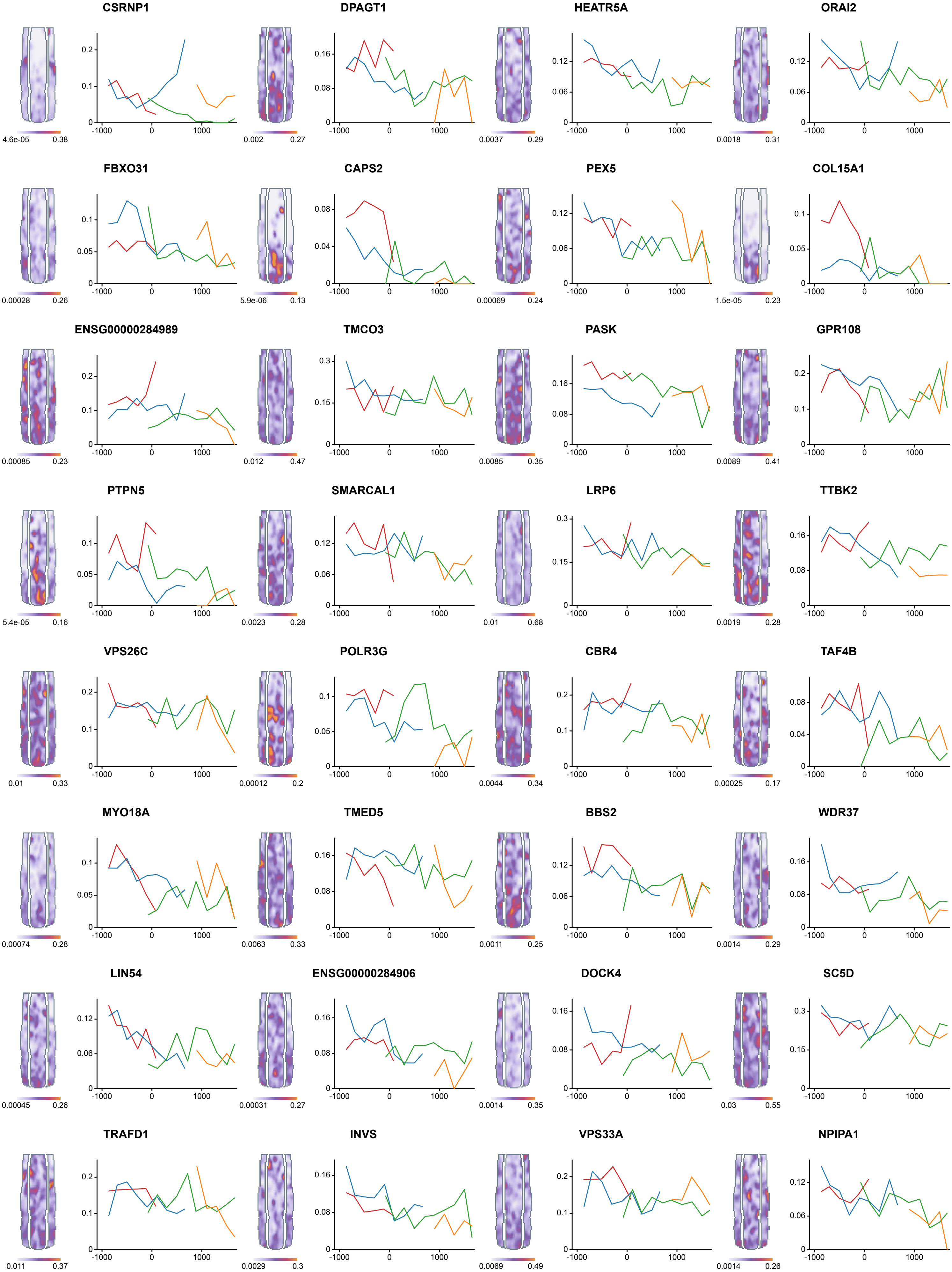

CSRNP1
0.2 0.1 0
-1000 0 1000
4.6e-05 0.38
DPAGT1
0.16 0.08 0
-1000 0 1000
0.002 0.27
HEATR5A
0.12 0.06 0
-1000 0 1000
0.0037 0.29
ORAI2
0.12 0.06 0
-1000 0 1000
0.0018 0.31
FBXO31
0.1 0.05 0
-1000 0 1000
0.00028 0.26
CAPS2
0.08 0.04 0
-1000 0 1000
5.9e-06 0.13
PEX5
0.12 0.06 0
-1000 0 1000
0.00069 0.24
COL15A1
0.1 0.05 0
-1000 0 1000
1.5e-05 0.23
ENSG00000284989
0.2 0.1 0
-1000 0 1000
0.00085 0.23
TMCO3
0.3 0.15 0
-1000 0 1000
0.012 0.47
PASK
0.16 0.08 0
-1000 0 1000
0.0085 0.35
GPR108
0.2 0.1 0
-1000 0 1000
0.0089 0.41
PTPN5
0.1 0.05 0
-1000 0 1000
5.4e-05 0.16
SMARCAL1
0.12 0.06 0
-1000 0 1000
0.0023 0.28
LRP6
0.3 0.15 0
-1000 0 1000
0.01 0.68
TTBK2
0.16 0.08 0
-1000 0 1000
0.0019 0.28
VPS26C
0.2 0.1 0
-1000 0 1000
0.01 0.33
POLR3G
0.1 0.05 0
-1000 0 1000
0.00012 0.2
CBR4
0.2 0.1 0
-1000 0 1000
0.0044 0.34
TAF4B
0.08 0.04 0
-1000 0 1000
0.00025 0.17
MYO18A
0.1 0.05 0
-1000 0 1000
0.00074 0.28
TMED5
0.16 0.08 0
-1000 0 1000
0.0063 0.33
BBS2
0.12 0.06 0
-1000 0 1000
0.0011 0.25
WDR37
0.16 0.08 0
-1000 0 1000
0.0014 0.29
LIN54
0.12 0.06 0
-1000 0 1000
0.00045 0.26
ENSG00000284906
0.16 0.08 0
-1000 0 1000
0.00031 0.27
DOCK4
0.16 0.08 0
-1000 0 1000
0.0014 0.35
SC5D
0.3 0.15 0
-1000 0 1000
0.03 0.55
TRAFD1
0.2 0.1 0
-1000 0 1000
0.011 0.37
INVS
0.16 0.08 0
-1000 0 1000
0.0029 0.3
VPS33A
0.2 0.1 0
-1000 0 1000
0.0069 0.49
NPIPA1
0.12 0.06 0
-1000 0 1000
0.0014 0.26

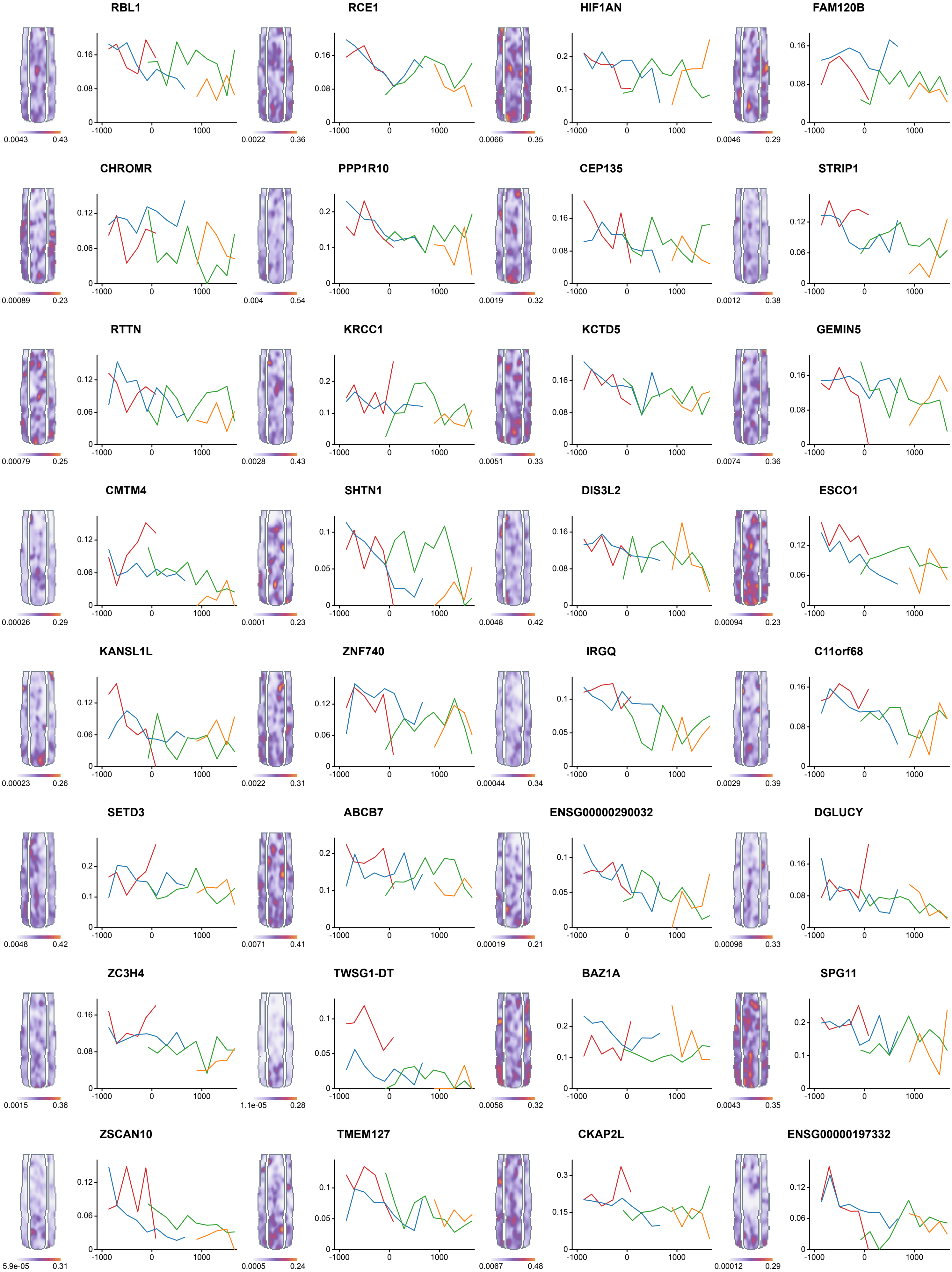


RBL1
0.16
0.08
0
-1000 0 1000
0.0043 0.43
RCE1
0.16
0.08
0
-1000 0 1000
0.0022 0.36
HIF1AN
0.2
0.1
0
-1000 0 1000
0.0066 0.35
FAM120B
0.16
0.08
0
-1000 0 1000
0.0046 0.29
CHROMR
0.12
0.06
0
-1000 0 1000
0.00089 0.23
PPP1R10
0.2
0.1
0
-1000 0 1000
0.004 0.54
CEP135
0.16
0.08
0
-1000 0 1000
0.0019 0.32
STRIP1
0.12
0.06
0
-1000 0 1000
0.0012 0.38
RTTN
0.12
0.06
0
-1000 0 1000
0.00079 0.25
KRCC1
0.2
0.1
0
-1000 0 1000
0.0028 0.43
KCTD5
0.16
0.08
0
-1000 0 1000
0.0051 0.33
GEMIN5
0.16
0.08
0
-1000 0 1000
0.0074 0.36
CMTM4
0.12
0.06
0
-1000 0 1000
0.00026 0.29
SHTN1
0.1
0.05
0
-1000 0 1000
0.0001 0.23
DIS3L2
0.16
0.08
0
-1000 0 1000
0.0048 0.42
ESCO1
0.12
0.06
0
-1000 0 1000
0.00094 0.23
KANSL1L
0.12
0.06
0
-1000 0 1000
0.00023 0.26
ZNF740
0.12
0.06
0
-1000 0 1000
0.0022 0.31
IRGQ
0.1
0.05
0
-1000 0 1000
0.00044 0.34
C11orf68
0.16
0.08
0
-1000 0 1000
0.0029 0.39
SETD3
0.2
0.1
0
-1000 0 1000
0.0048 0.42
ABCB7
0.2
0.1
0
-1000 0 1000
0.0071 0.41
ENSG00000290032
0.1
0.05
0
-1000 0 1000
0.00019 0.21
DGLUCY
0.16
0.08
0
-1000 0 1000
0.00096 0.33
ZC3H4
0.16
0.08
0
-1000 0 1000
0.0015 0.36
TWSG1-DT
0.1
0.05
0
-1000 0 1000
1.1e-05 0.28
BAZ1A
0.2
0.1
0
-1000 0 1000
0.0058 0.32
SPG11
0.2
0.1
0
-1000 0 1000
0.0043 0.35
ZSCAN10
0.12
0.06
0
-1000 0 1000
5.9e-05 0.31
TMEM127
0.1
0.05
0
-1000 0 1000
0.0005 0.24
CKAP2L
0.3
0.15
0
-1000 0 1000
0.0067 0.48
ENSG00000197332
0.12
0.06
0
-1000 0 1000
0.00012 0.29

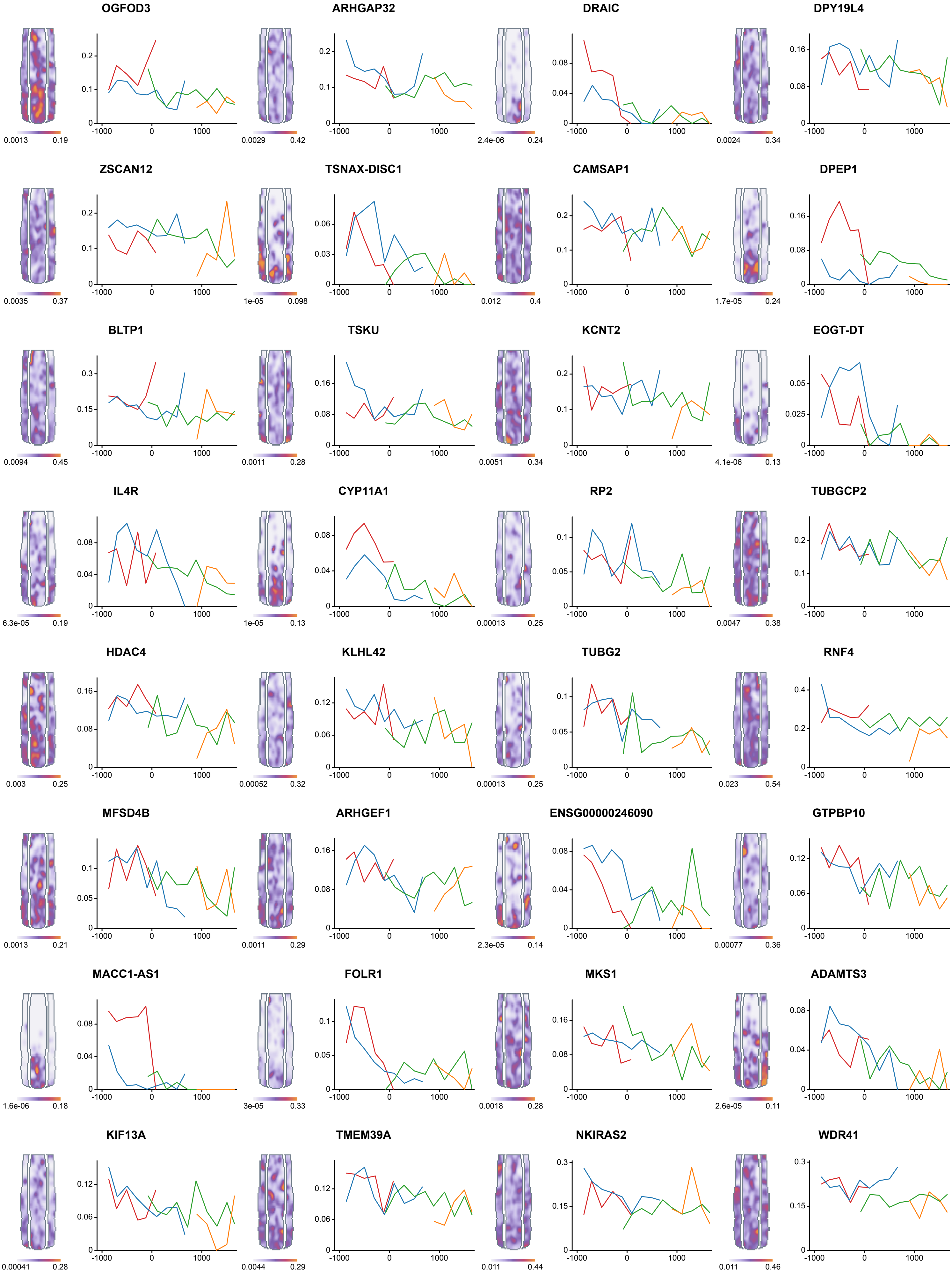

OGFOD3
0.2
0.1
0
-1000 0 1000
0.0013 0.19

ARHGAP32
0.2
0.1
0
-1000 0 1000
0.0029 0.42

DRAIC
0.08
0.04
0
-1000 0 1000
2.4e-06 0.24

DPY19L4
0.16
0.08
0
-1000 0 1000
0.0024 0.34

ZSCAN12
0.2
0.1
0
-1000 0 1000
0.0035 0.37

TSNAX-DISC1
0.06
0.03
0
-1000 0 1000
1e-05 0.098

CAMSAP1
0.2
0.1
0
-1000 0 1000
0.012 0.4

DPEP1
0.16
0.08
0
-1000 0 1000
1.7e-05 0.24

BLTP1
0.3
0.15
0
-1000 0 1000
0.0094 0.45

TSKU
0.16
0.08
0
-1000 0 1000
0.0011 0.28

KCNT2
0.2
0.1
0
-1000 0 1000
0.0051 0.34

EOGT-DT
0.05
0.025
0
-1000 0 1000
4.1e-06 0.13

IL4R
0.08
0.04
0
-1000 0 1000
6.3e-05 0.19

CYP11A1
0.08
0.04
0
-1000 0 1000
1e-05 0.13

RP2
0.1
0.05
0
-1000 0 1000
0.00013 0.25

TUBGCP2
0.2
0.1
0
-1000 0 1000
0.0047 0.38

HDAC4
0.16
0.08
0
-1000 0 1000
0.003 0.25

KLHL42
0.12
0.06
0
-1000 0 1000
0.00052 0.32

TUBG2
0.1
0.05
0
-1000 0 1000
0.00013 0.25

RNF4
0.4
0.2
0
-1000 0 1000
0.023 0.54

MFSD4B
0.1
0.05
0
-1000 0 1000
0.0013 0.21

ARHGEF1
0.16
0.08
0
-1000 0 1000
0.0011 0.29

ENSG00000246090
0.08
0.04
0
-1000 0 1000
2.3e-05 0.14

GTPBP10
0.12
0.06
0
-1000 0 1000
0.00077 0.36

MACC1-AS1
0.08
0.04
0
-1000 0 1000
1.6e-06 0.18

FOLR1
0.1
0.05
0
-1000 0 1000
3e-05 0.33

MKS1
0.16
0.08
0
-1000 0 1000
0.0018 0.28

ADAMTS3
0.08
0.04
0
-1000 0 1000
2.6e-05 0.11

KIF13A
0.12
0.06
0
-1000 0 1000
0.00041 0.28

TMEM39A
0.12
0.06
0
-1000 0 1000
0.0044 0.29

NKIRAS2
0.3
0.15
0
-1000 0 1000
0.011 0.44

WDR41
0.3
0.15
0
-1000 0 1000
0.011 0.46

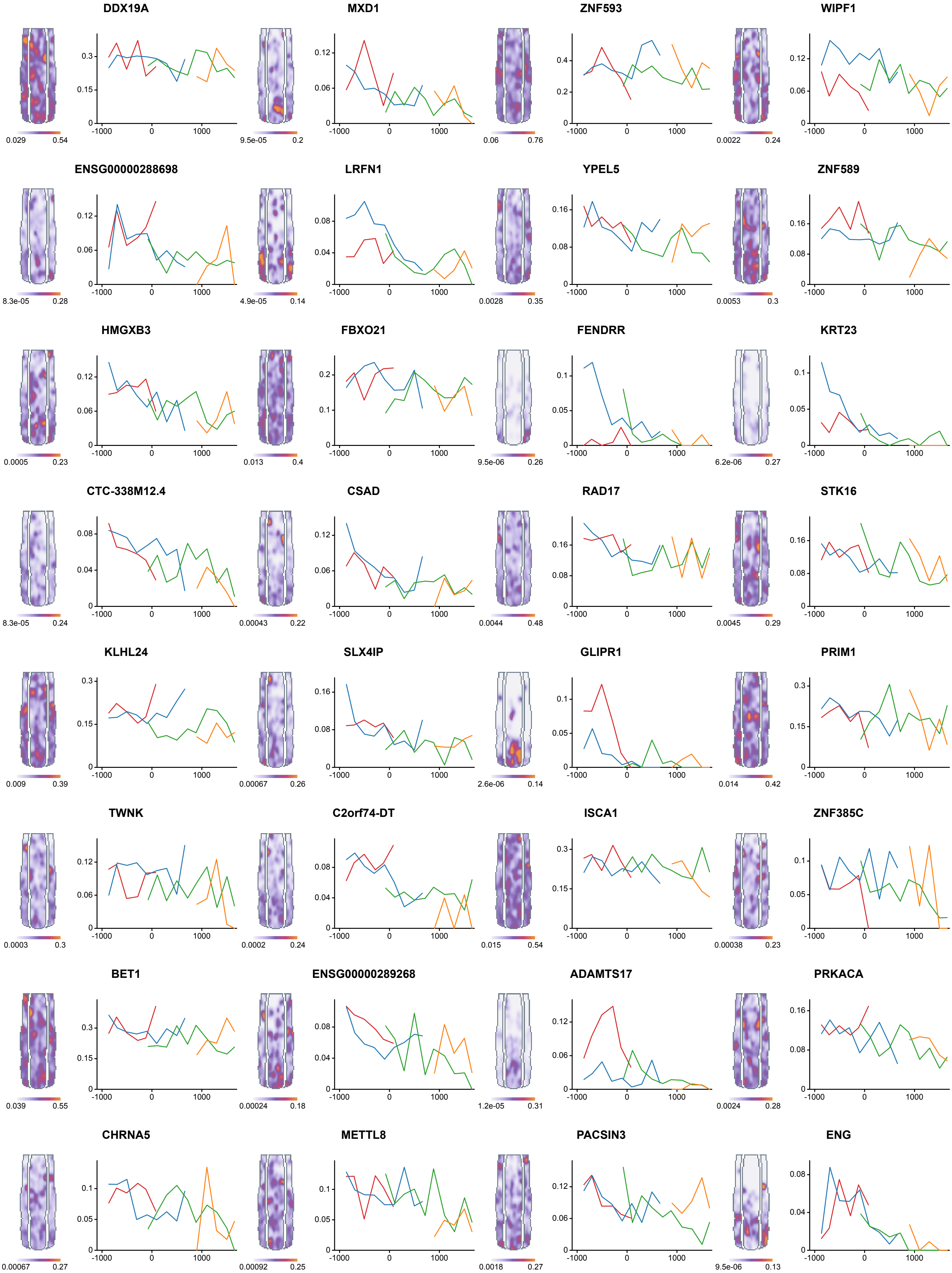

DDX19A
0.3 0.15 0
-1000 0 1000
0.029 0.54
MXD1
0.12 0.06 0
-1000 0 1000
9.5e-05 0.2
ZNF593
0.4 0.2 0
-1000 0 1000
0.06 0.76
WIPF1
0.12 0.06 0
-1000 0 1000
0.0022 0.24
ENSG00000288698
0.12 0.06 0
-1000 0 1000
8.3e-05 0.28
LRFN1
0.08 0.04 0
-1000 0 1000
4.9e-05 0.14
YPEL5
0.16 0.08 0
-1000 0 1000
0.0028 0.35
ZNF589
0.16 0.08 0
-1000 0 1000
0.0053 0.3
HMGXB3
0.12 0.06 0
-1000 0 1000
0.0005 0.23
FBXO21
0.2 0.1 0
-1000 0 1000
0.013 0.4
FENDRR
0.1 0.05 0
-1000 0 1000
9.5e-06 0.26
KRT23
0.1 0.05 0
-1000 0 1000
6.2e-06 0.27
CTC-338M12.4
0.08 0.04 0
-1000 0 1000
8.3e-05 0.24
CSAD
0.12 0.06 0
-1000 0 1000
0.00043 0.22
RAD17
0.16 0.08 0
-1000 0 1000
0.0044 0.48
STK16
0.16 0.08 0
-1000 0 1000
0.0045 0.29
KLHL24
0.3 0.15 0
-1000 0 1000
0.009 0.39
SLX4IP
0.16 0.08 0
-1000 0 1000
0.00067 0.26
GLIPR1
0.1 0.05 0
-1000 0 1000
2.6e-06 0.14
PRIM1
0.3 0.15 0
-1000 0 1000
0.014 0.42
TWNK
0.12 0.06 0
-1000 0 1000
0.0003 0.3
C2orf74-DT
0.08 0.04 0
-1000 0 1000
0.0002 0.24
ISCA1
0.3 0.15 0
-1000 0 1000
0.015 0.54
ZNF385C
0.1 0.05 0
-1000 0 1000
0.00038 0.23
BET1
0.3 0.15 0
-1000 0 1000
0.039 0.55
ENSG00000289268
0.08 0.04 0
-1000 0 1000
0.00024 0.18
ADAMTS17
0.12 0.06 0
-1000 0 1000
1.2e-05 0.31
PRKACA
0.16 0.08 0
-1000 0 1000
0.0024 0.28
CHRNA5
0.1 0.05 0
-1000 0 1000
0.00067 0.27
METTL8
0.1 0.05 0
-1000 0 1000
0.00092 0.25
PACSIN3
0.12 0.06 0
-1000 0 1000
0.0018 0.27
ENG
0.08 0.04 0
-1000 0 1000
9.5e-06 0.13

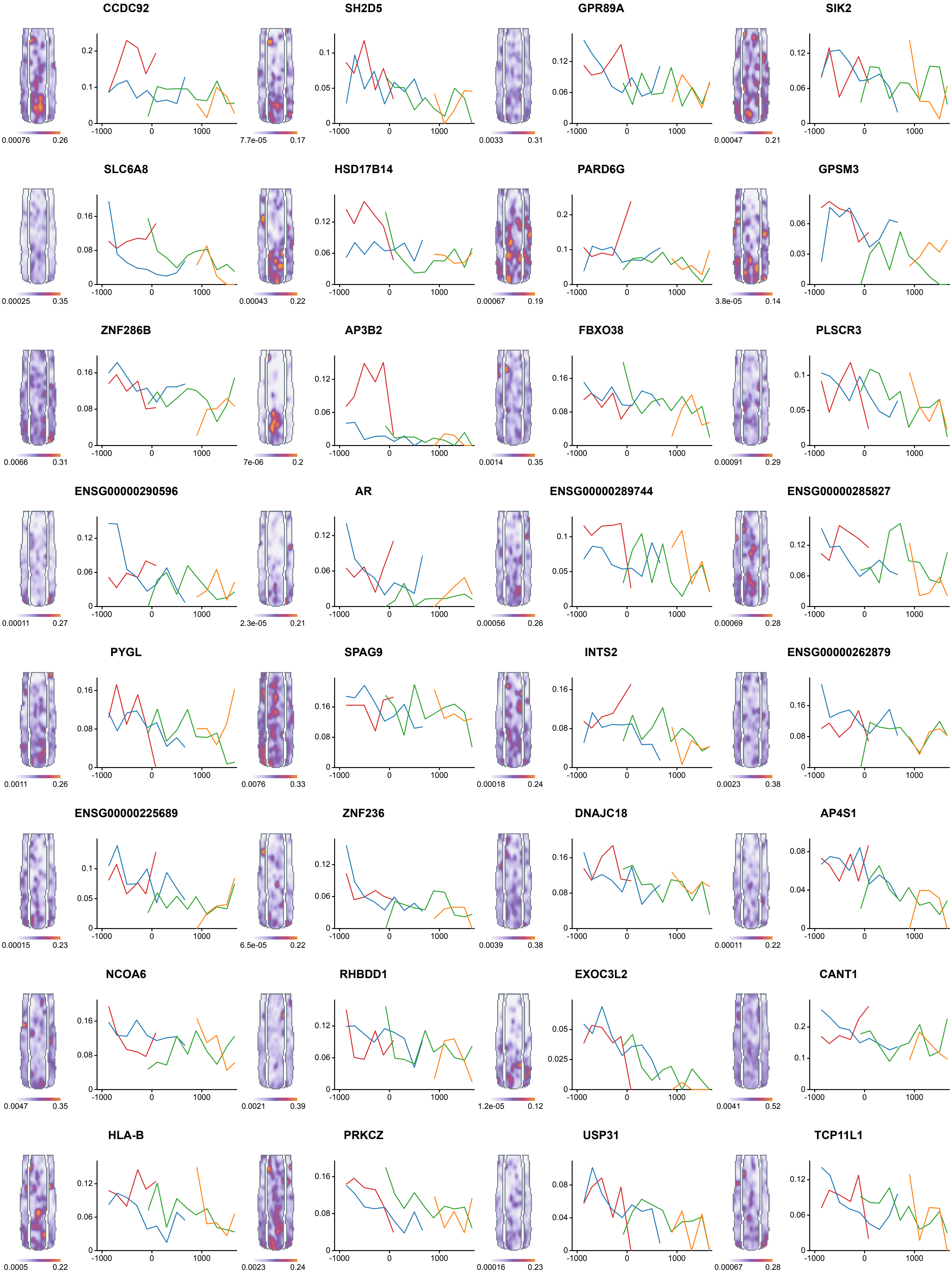

CCDC92
0.2 0.1 0
-1000 0 1000
0.00076 0.26
SH2D5
0.1 0.05 0
-1000 0 1000
7.7e-05 0.17
GPR89A
0.12 0.06 0
-1000 0 1000
0.0033 0.31
SIK2
0.12 0.06 0
-1000 0 1000
0.00047 0.21
SLC6A8
0.16 0.08 0
-1000 0 1000
0.00025 0.35
HSD17B14
0.12 0.06 0
-1000 0 1000
0.00043 0.22
PARD6G
0.2 0.1 0
-1000 0 1000
0.00067 0.19
GPSM3
0.06 0.03 0
-1000 0 1000
3.8e-05 0.14
ZNF286B
0.16 0.08 0
-1000 0 1000
0.0066 0.31
AP3B2
0.12 0.06 0
-1000 0 1000
7e-06 0.2
FBXO38
0.16 0.08 0
-1000 0 1000
0.0014 0.35
PLSCR3
0.1 0.05 0
-1000 0 1000
0.00091 0.29
ENSG00000290596
0.12 0.06 0
-1000 0 1000
0.00011 0.27
AR
0.12 0.06 0
-1000 0 1000
2.3e-05 0.21
ENSG00000289744
0.1 0.05 0
-1000 0 1000
0.00056 0.26
ENSG00000285827
0.12 0.06 0
-1000 0 1000
0.00069 0.28
PYGL
0.16 0.08 0
-1000 0 1000
0.0011 0.26
SPAG9
0.16 0.08 0
-1000 0 1000
0.0076 0.33
INTS2
0.16 0.08 0
-1000 0 1000
0.00018 0.24
ENSG00000262879
0.16 0.08 0
-1000 0 1000
0.0023 0.38
ENSG00000225689
0.1 0.05 0
-1000 0 1000
0.00015 0.23
ZNF236
0.12 0.06 0
-1000 0 1000
6.5e-05 0.22
DNAJC18
0.16 0.08 0
-1000 0 1000
0.0039 0.38
AP4S1
0.08 0.04 0
-1000 0 1000
0.00011 0.22
NCOA6
0.16 0.08 0
-1000 0 1000
0.0047 0.35
RHBDD1
0.12 0.06 0
-1000 0 1000
0.0021 0.39
EXOC3L2
0.05 0.025 0
-1000 0 1000
1.2e-05 0.12
CANT1
0.2 0.1 0
-1000 0 1000
0.0041 0.52
HLA-B
0.12 0.06 0
-1000 0 1000
0.0005 0.22
PRKCZ
0.16 0.08 0
-1000 0 1000
0.0023 0.24
USP31
0.08 0.04 0
-1000 0 1000
0.00016 0.23
TCP11L1
0.12 0.06 0
-1000 0 1000
0.00067 0.28

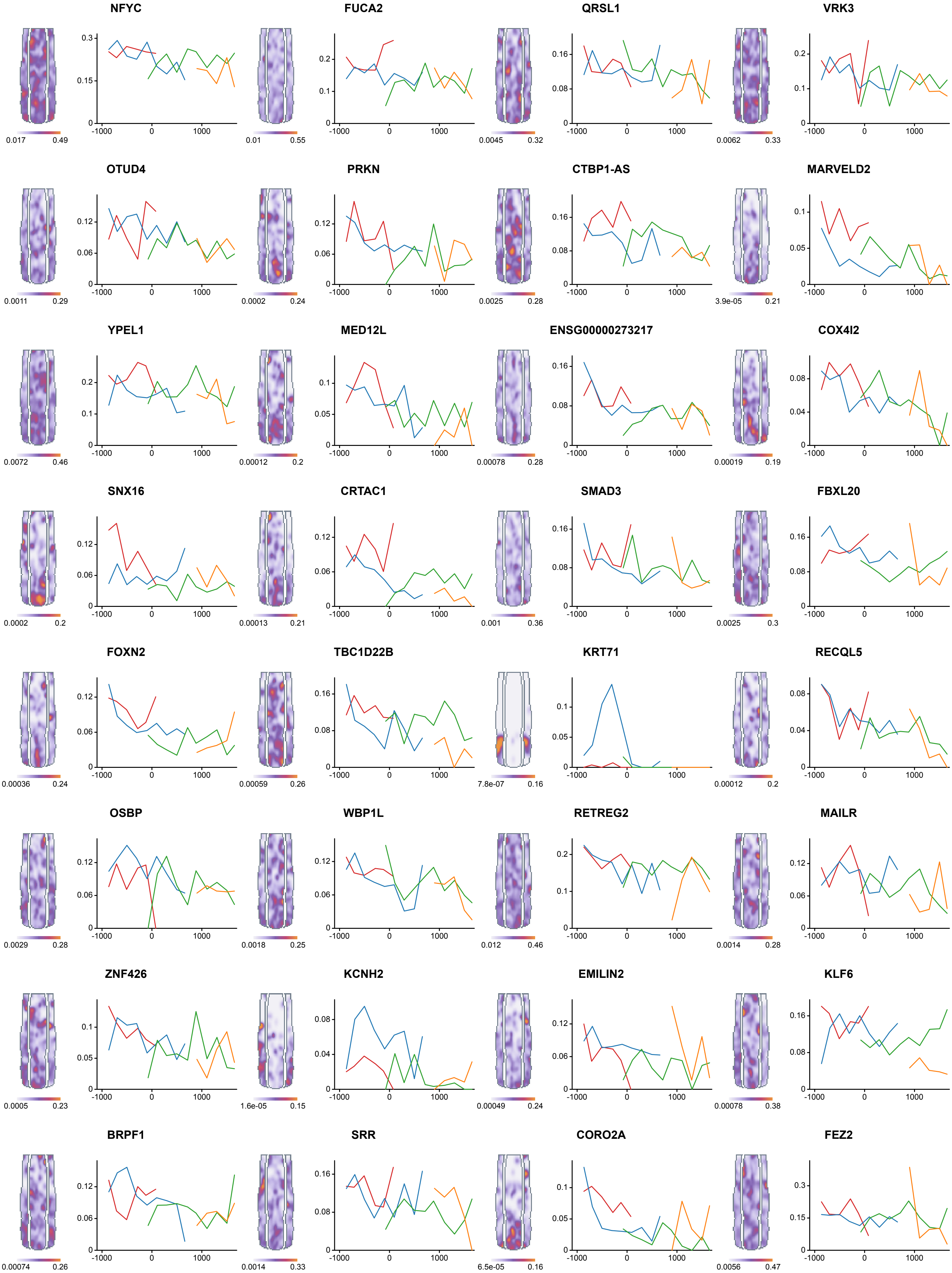

NFYC
0.3
0.15
0
-1000 0 1000
0.017 0.49
FUCA2
0.2
0.1
0
-1000 0 1000
0.01 0.55
QRSL1
0.16
0.08
0
-1000 0 1000
0.0045 0.32
VRK3
0.2
0.1
0
-1000 0 1000
0.0062 0.33
OTUD4
0.12
0.06
0
-1000 0 1000
0.0011 0.29
PRKN
0.12
0.06
0
-1000 0 1000
0.0002 0.24
CTBP1-AS
0.16
0.08
0
-1000 0 1000
0.0025 0.28
MARVELD2
0.1
0.05
0
-1000 0 1000
3.9e-05 0.21
YPEL1
0.2
0.1
0
-1000 0 1000
0.0072 0.46
MED12L
0.1
0.05
0
-1000 0 1000
0.00012 0.2
ENSG00000273217
0.16
0.08
0
-1000 0 1000
0.00078 0.28
COX4I2
0.08
0.04
0
-1000 0 1000
0.00019 0.19
SNX16
0.12
0.06
0
-1000 0 1000
0.0002 0.2
CRTAC1
0.12
0.06
0
-1000 0 1000
0.00013 0.21
SMAD3
0.16
0.08
0
-1000 0 1000
0.001 0.36
FBXL20
0.16
0.08
0
-1000 0 1000
0.0025 0.3
FOXN2
0.12
0.06
0
-1000 0 1000
0.00036 0.24
TBC1D22B
0.16
0.08
0
-1000 0 1000
0.00059 0.26
KRT71
0.1
0.05
0
-1000 0 1000
7.8e-07 0.16
RECQL5
0.08
0.04
0
-1000 0 1000
0.00012 0.2
OSBP
0.12
0.06
0
-1000 0 1000
0.0029 0.28
WBP1L
0.12
0.06
0
-1000 0 1000
0.0018 0.25
RETREG2
0.2
0.1
0
-1000 0 1000
0.012 0.46
MAILR
0.12
0.06
0
-1000 0 1000
0.0014 0.28
ZNF426
0.1
0.05
0
-1000 0 1000
0.0005 0.23
KCNH2
0.08
0.04
0
-1000 0 1000
1.6e-05 0.15
EMILIN2
0.12
0.06
0
-1000 0 1000
0.00049 0.24
KLF6
0.16
0.08
0
-1000 0 1000
0.00078 0.38
BRPF1
0.12
0.06
0
-1000 0 1000
0.00074 0.26
SRR
0.16
0.08
0
-1000 0 1000
0.0014 0.33
CORO2A
0.1
0.05
0
-1000 0 1000
6.5e-05 0.16
FEZ2
0.3
0.15
0
-1000 0 1000
0.0056 0.47

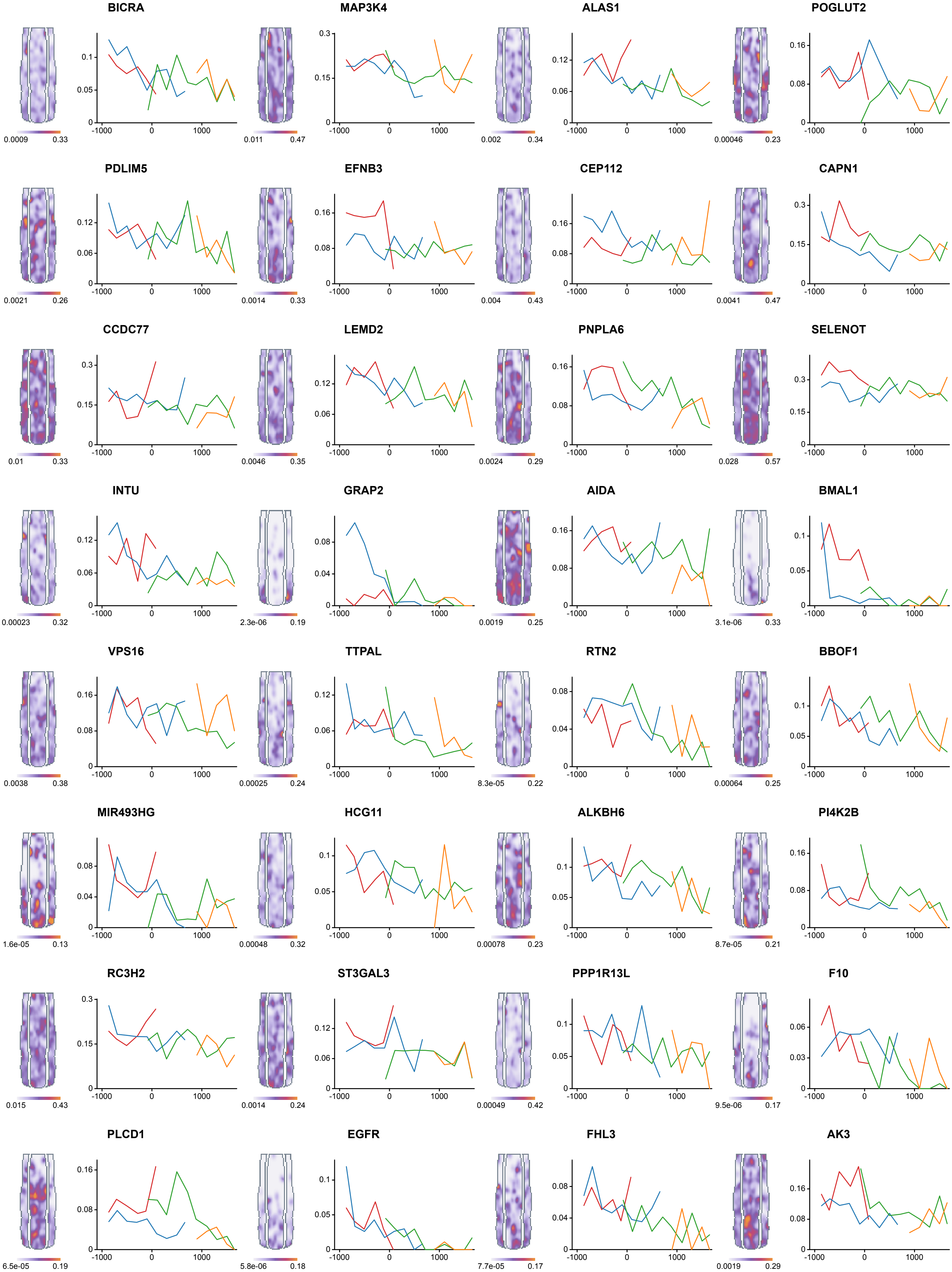

BICRA
0.1
0.05
0
-1000 0 1000
0.0009 0.33
MAP3K4
0.3
0.15
0
-1000 0 1000
0.011 0.47
ALAS1
0.12
0.06
0
-1000 0 1000
0.002 0.34
POGLUT2
0.16
0.08
0
-1000 0 1000
0.00046 0.23
PDLIM5
0.12
0.06
0
-1000 0 1000
0.0021 0.26
EFNB3
0.16
0.08
0
-1000 0 1000
0.0014 0.33
CEP112
0.16
0.08
0
-1000 0 1000
0.004 0.43
CAPN1
0.3
0.15
0
-1000 0 1000
0.0041 0.47
CCDC77
0.3
0.15
0
-1000 0 1000
0.01 0.33
LEMD2
0.12
0.06
0
-1000 0 1000
0.0046 0.35
PNPLA6
0.16
0.08
0
-1000 0 1000
0.0024 0.29
SELENOT
0.3
0.15
0
-1000 0 1000
0.028 0.57
INTU
0.12
0.06
0
-1000 0 1000
0.00023 0.32
GRAP2
0.08
0.04
0
-1000 0 1000
2.3e-06 0.19
AIDA
0.16
0.08
0
-1000 0 1000
0.0019 0.25
BMAL1
0.1
0.05
0
-1000 0 1000
3.1e-06 0.33
VPS16
0.16
0.08
0
-1000 0 1000
0.0038 0.38
TTPAL
0.12
0.06
0
-1000 0 1000
0.00025 0.24
RTN2
0.08
0.04
0
-1000 0 1000
8.3e-05 0.22
BBOF1
0.1
0.05
0
-1000 0 1000
0.00064 0.25
MIR493HG
0.08
0.04
0
-1000 0 1000
1.6e-05 0.13
HCG11
0.1
0.05
0
-1000 0 1000
0.00048 0.32
ALKBH6
0.1
0.05
0
-1000 0 1000
0.00078 0.23
PI4K2B
0.16
0.08
0
-1000 0 1000
8.7e-05 0.21
RC3H2
0.3
0.15
0
-1000 0 1000
0.015 0.43
ST3GAL3
0.12
0.06
0
-1000 0 1000
0.0014 0.24
PPP1R13L
0.1
0.05
0
-1000 0 1000
0.00049 0.42
F10
0.06
0.03
0
-1000 0 1000
9.5e-06 0.17
PLCD1
0.16
0.08
0
-1000 0 1000
6.5e-05 0.19
EGFR
0.1
0.05
0
-1000 0 1000
5.8e-06 0.18
FHL3
0.08
0.04
0
-1000 0 1000
7.7e-05 0.17
AK3
0.16
0.08
0
-1000 0 1000
0.0019 0.29

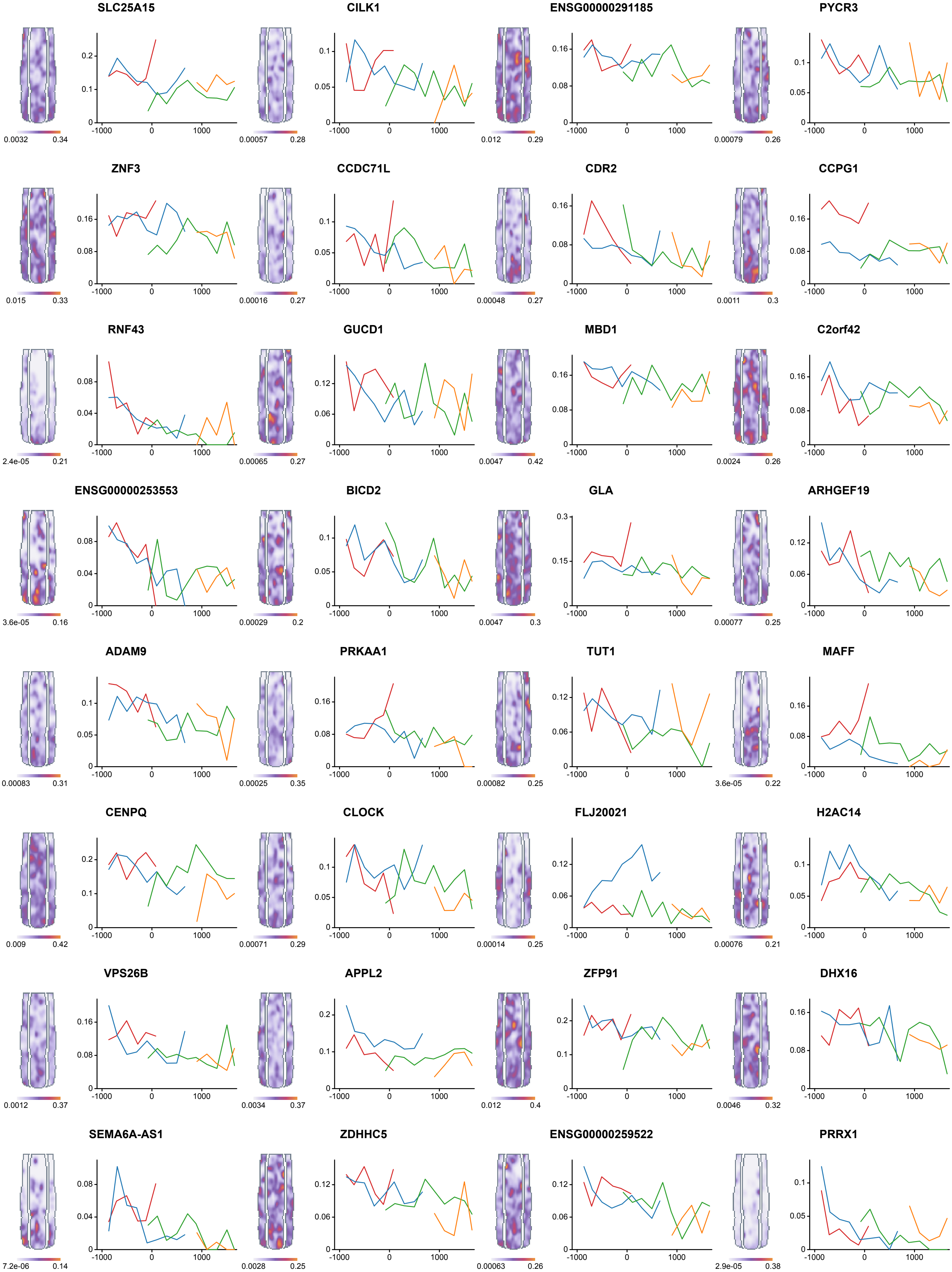

SLC25A15
0.2
0.1
0
-1000 0 1000
0.0032 0.34

CILK1
0.1
0.05
0
-1000 0 1000
0.00057 0.28

ENSG00000291185
0.16
0.08
0
-1000 0 1000
0.012 0.29

PYCR3
0.1
0.05
0
-1000 0 1000
0.00079 0.26

ZNF3
0.16
0.08
0
-1000 0 1000
0.015 0.33

CCDC71L
0.1
0.05
0
-1000 0 1000
0.00016 0.27

CDR2
0.16
0.08
0
-1000 0 1000
0.00048 0.27

CCPG1
0.16
0.08
0
-1000 0 1000
0.0011 0.3

RNF43
0.08
0.04
0
-1000 0 1000
2.4e-05 0.21

GUCD1
0.12
0.06
0
-1000 0 1000
0.00065 0.27

MBD1
0.16
0.08
0
-1000 0 1000
0.0047 0.42

C2orf42
0.16
0.08
0
-1000 0 1000
0.0024 0.26

ENSG00000253553
0.08
0.04
0
-1000 0 1000
3.6e-05 0.16

BICD2
0.1
0.05
0
-1000 0 1000
0.00029 0.2

GLA
0.3
0.15
0
-1000 0 1000
0.0047 0.3

ARHGEF19
0.12
0.06
0
-1000 0 1000
0.00077 0.25

ADAM9
0.1
0.05
0
-1000 0 1000
0.00083 0.31

PRKAA1
0.16
0.08
0
-1000 0 1000
0.00025 0.35

TUT1
0.12
0.06
0
-1000 0 1000
0.00082 0.25

MAFF
0.16
0.08
0
-1000 0 1000
3.6e-05 0.22

CENPQ
0.2
0.1
0
-1000 0 1000
0.009 0.42

CLOCK
0.1
0.05
0
-1000 0 1000
0.00071 0.29

FLJ20021
0.12
0.06
0
-1000 0 1000
0.00014 0.25

H2AC14
0.1
0.05
0
-1000 0 1000
0.00076 0.21

VPS26B
0.16
0.08
0
-1000 0 1000
0.0012 0.37

APPL2
0.2
0.1
0
-1000 0 1000
0.0034 0.37

ZFP91
0.2
0.1
0
-1000 0 1000
0.012 0.4

DHX16
0.16
0.08
0
-1000 0 1000
0.0046 0.32

SEMA6A-AS1
0.08
0.04
0
-1000 0 1000
7.2e-06 0.14

ZDHHC5
0.12
0.06
0
-1000 0 1000
0.0028 0.25

ENSG00000259522
0.12
0.06
0
-1000 0 1000
0.00063 0.26

PRRX1
0.1
0.05
0
-1000 0 1000
2.9e-05 0.38

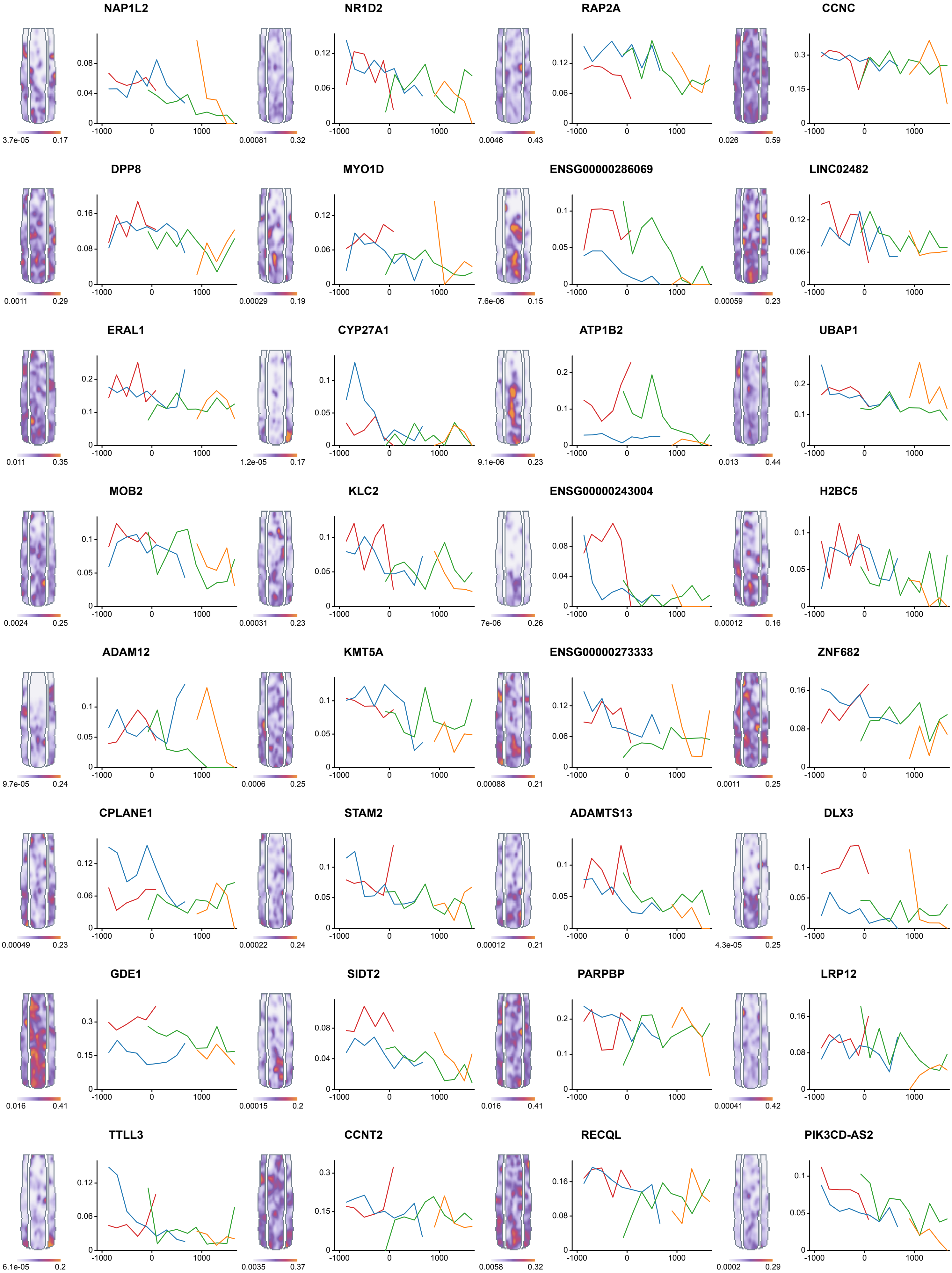

NAP1L2
0.08
0.04
0
-1000 0 1000
3.7e-05 0.17

NR1D2
0.12
0.06
0
-1000 0 1000
0.00081 0.32

RAP2A
0.12
0.06
0
-1000 0 1000
0.0046 0.43

CCNC
0.3
0.15
0
-1000 0 1000
0.026 0.59

DPP8
0.16
0.08
0
-1000 0 1000
0.0011 0.29

MYO1D
0.12
0.06
0
-1000 0 1000
0.00029 0.19

ENSG00000286069
0.1
0.05
0
-1000 0 1000
7.6e-06 0.15

LINC02482
0.12
0.06
0
-1000 0 1000
0.00059 0.23

ERAL1
0.2
0.1
0
-1000 0 1000
0.011 0.35

CYP27A1
0.1
0.05
0
-1000 0 1000
1.2e-05 0.17

ATP1B2
0.2
0.1
0
-1000 0 1000
9.1e-06 0.23

UBAP1
0.2
0.1
0
-1000 0 1000
0.013 0.44

MOB2
0.1
0.05
0
-1000 0 1000
0.0024 0.25

KLC2
0.1
0.05
0
-1000 0 1000
0.00031 0.23

ENSG00000243004
0.08
0.04
0
-1000 0 1000
7e-06 0.26

H2BC5
0.1
0.05
0
-1000 0 1000
0.00012 0.16

ADAM12
0.1
0.05
0
-1000 0 1000
9.7e-05 0.24

KMT5A
0.1
0.05
0
-1000 0 1000
0.0006 0.25

ENSG00000273333
0.12
0.06
0
-1000 0 1000
0.00088 0.21

ZNF682
0.16
0.08
0
-1000 0 1000
0.0011 0.25

CPLANE1
0.12
0.06
0
-1000 0 1000
0.00049 0.23

STAM2
0.1
0.05
0
-1000 0 1000
0.00022 0.24

ADAMTS13
0.1
0.05
0
-1000 0 1000
0.00012 0.21

DLX3
0.1
0.05
0
-1000 0 1000
4.3e-05 0.25

GDE1
0.3
0.15
0
-1000 0 1000
0.016 0.41

SIDT2
0.08
0.04
0
-1000 0 1000
0.00015 0.2

PARPBP
0.2
0.1
0
-1000 0 1000
0.016 0.41

LRP12
0.16
0.08
0
-1000 0 1000
0.00041 0.42

TTLL3
0.12
0.06
0
-1000 0 1000
6.1e-05 0.2

CCNT2
0.3
0.15
0
-1000 0 1000
0.0035 0.37

RECQL
0.16
0.08
0
-1000 0 1000
0.0058 0.32

PIK3CD-AS2
0.1
0.05
0
-1000 0 1000
0.0002 0.29

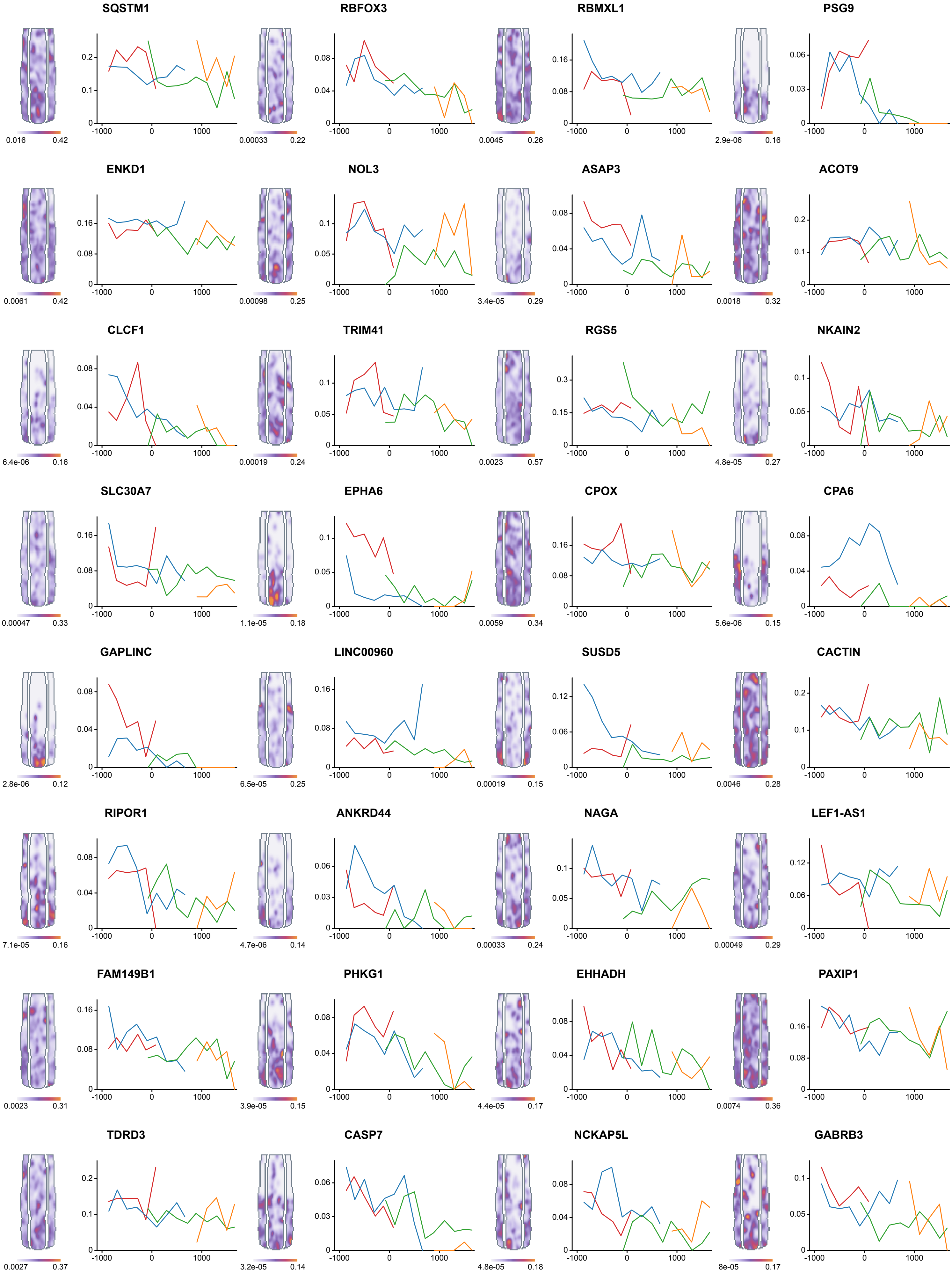

SQSTM1
0.2
0.1
0
-1000 0 1000
0.016 0.42

RBFOX3
0.08
0.04
0
-1000 0 1000
0.00033 0.22

RBMXL1
0.16
0.08
0
-1000 0 1000
0.0045 0.26

PSG9
0.06
0.03
0
-1000 0 1000
2.9e-06 0.16

ENKD1
0.16
0.08
0
-1000 0 1000
0.0061 0.42

NOL3
0.1
0.05
0
-1000 0 1000
0.00098 0.25

ASAP3
0.08
0.04
0
-1000 0 1000
3.4e-05 0.29

ACOT9
0.2
0.1
0
-1000 0 1000
0.0018 0.32

CLCF1
0.08
0.04
0
-1000 0 1000
6.4e-06 0.16

TRIM41
0.1
0.05
0
-1000 0 1000
0.00019 0.24

RGS5
0.3
0.15
0
-1000 0 1000
0.0023 0.57

NKAIN2
0.1
0.05
0
-1000 0 1000
4.8e-05 0.27

SLC30A7
0.16
0.08
0
-1000 0 1000
0.00047 0.33

EPHA6
0.1
0.05
0
-1000 0 1000
1.1e-05 0.18

CPOX
0.16
0.08
0
-1000 0 1000
0.0059 0.34

CPA6
0.08
0.04
0
-1000 0 1000
5.6e-06 0.15

GAPLINC
0.08
0.04
0
-1000 0 1000
2.8e-06 0.12

LINC00960
0.16
0.08
0
-1000 0 1000
6.5e-05 0.25

SUSD5
0.12
0.06
0
-1000 0 1000
0.00019 0.15

CACTIN
0.2
0.1
0
-1000 0 1000
0.0046 0.28

RIPOR1
0.08
0.04
0
-1000 0 1000
7.1e-05 0.16

ANKRD44
0.06
0.03
0
-1000 0 1000
4.7e-06 0.14

NAGA
0.1
0.05
0
-1000 0 1000
0.00033 0.24

LEF1-AS1
0.12
0.06
0
-1000 0 1000
0.00049 0.29

FAM149B1
0.16
0.08
0
-1000 0 1000
0.0023 0.31

PHKG1
0.08
0.04
0
-1000 0 1000
3.9e-05 0.15

EHHADH
0.08
0.04
0
-1000 0 1000
4.4e-05 0.17

PAXIP1
0.16
0.08
0
-1000 0 1000
0.0074 0.36

TDRD3
0.2
0.1
0
-1000 0 1000
0.0027 0.37

CASP7
0.06
0.03
0
-1000 0 1000
3.2e-05 0.14

NCKAP5L
0.08
0.04
0
-1000 0 1000
4.8e-05 0.18

GABRB3
0.1
0.05
0
-1000 0 1000
8e-05 0.17

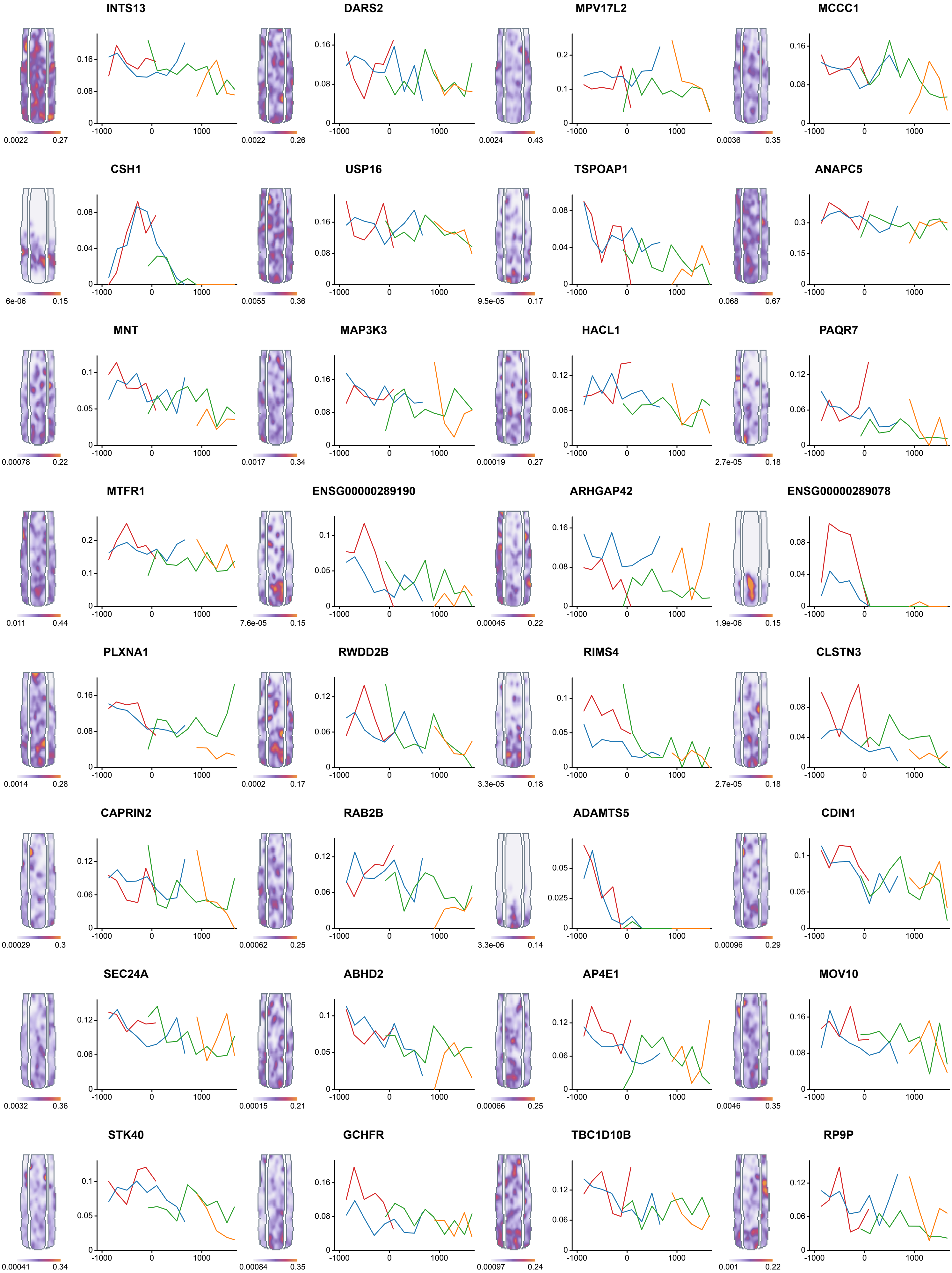

INTS13
0.16 0.08 0
-1000 0 1000
0.0022 0.27
DARS2
0.16 0.08 0
-1000 0 1000
0.0022 0.26
MPV17L2
0.2 0.1 0
-1000 0 1000
0.0024 0.43
MCCC1
0.16 0.08 0
-1000 0 1000
0.0036 0.35
CSH1
0.08 0.04 0
-1000 0 1000
6e-06 0.15
USP16
0.16 0.08 0
-1000 0 1000
0.0055 0.36
TSPOAP1
0.08 0.04 0
-1000 0 1000
9.5e-05 0.17
ANAPC5
0.3 0.15 0
-1000 0 1000
0.068 0.67
MNT
0.1 0.05 0
-1000 0 1000
0.00078 0.22
MAP3K3
0.16 0.08 0
-1000 0 1000
0.0017 0.34
HACL1
0.12 0.06 0
-1000 0 1000
0.00019 0.27
PAQR7
0.12 0.06 0
-1000 0 1000
2.7e-05 0.18
MTFR1
0.2 0.1 0
-1000 0 1000
0.011 0.44
ENSG00000289190
0.1 0.05 0
-1000 0 1000
7.6e-05 0.15
ARHGAP42
0.16 0.08 0
-1000 0 1000
0.00045 0.22
ENSG00000289078
0.08 0.04 0
-1000 0 1000
1.9e-06 0.15
PLXNA1
0.16 0.08 0
-1000 0 1000
0.0014 0.28
RWDD2B
0.12 0.06 0
-1000 0 1000
0.0002 0.17
RIMS4
0.1 0.05 0
-1000 0 1000
3.3e-05 0.18
CLSTN3
0.08 0.04 0
-1000 0 1000
2.7e-05 0.18
CAPRIN2
0.12 0.06 0
-1000 0 1000
0.00029 0.3
RAB2B
0.12 0.06 0
-1000 0 1000
0.00062 0.25
ADAMTS5
0.05 0.025 0
-1000 0 1000
3.3e-06 0.14
CDIN1
0.1 0.05 0
-1000 0 1000
0.00096 0.29
SEC24A
0.12 0.06 0
-1000 0 1000
0.0032 0.36
ABHD2
0.1 0.05 0
-1000 0 1000
0.00015 0.21
AP4E1
0.12 0.06 0
-1000 0 1000
0.00066 0.25
MOV10
0.16 0.08 0
-1000 0 1000
0.0046 0.35
STK40
0.1 0.05 0
-1000 0 1000
0.00041 0.34
GCHFR
0.16 0.08 0
-1000 0 1000
0.00084 0.35
TBC1D10B
0.12 0.06 0
-1000 0 1000
0.00097 0.24
RP9P
0.12 0.06 0
-1000 0 1000
0.001 0.22

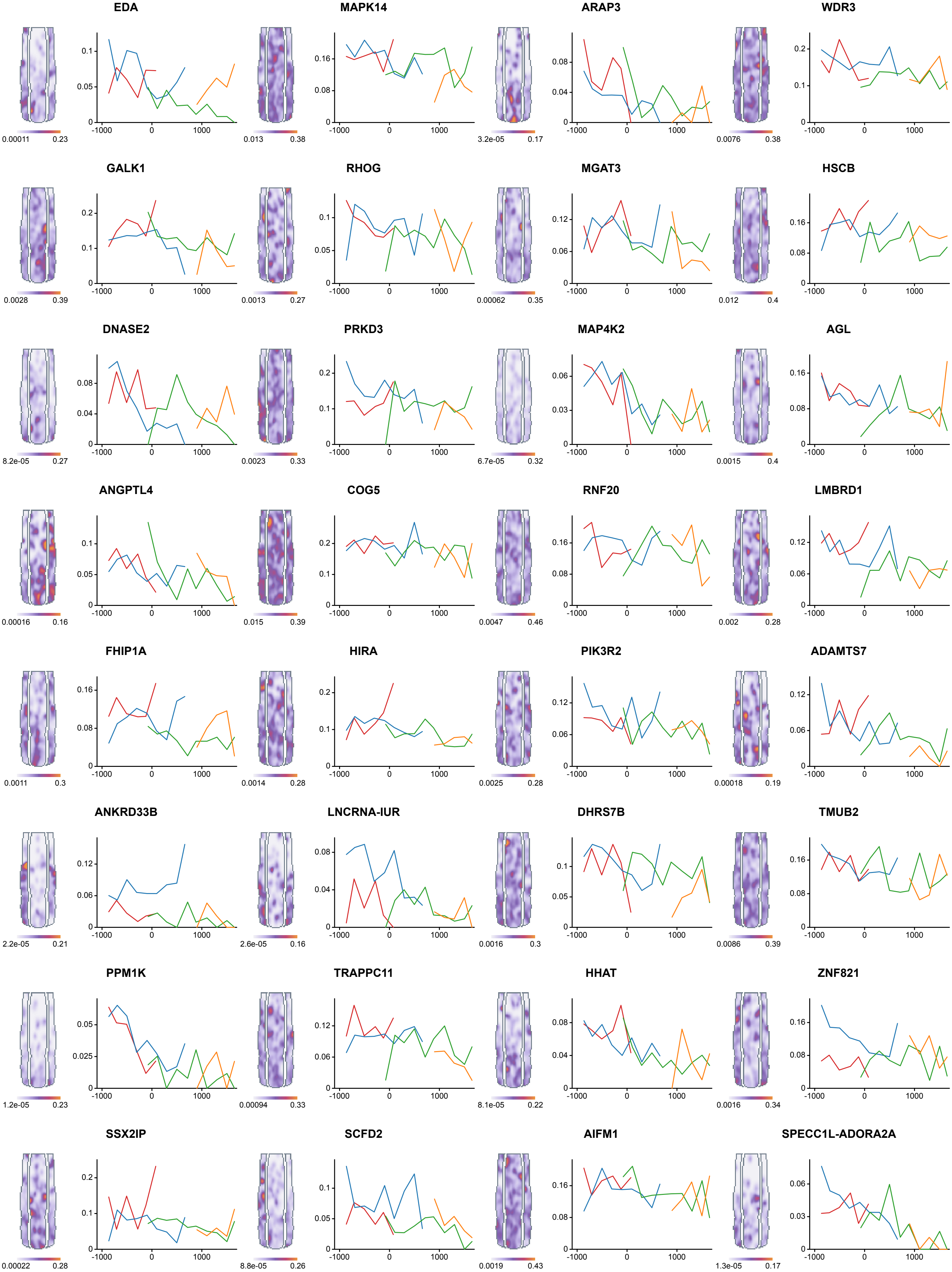

EDA
0.1
0.05
0
-1000 0 1000
0.00011 0.23

MAPK14
0.16
0.08
0
-1000 0 1000
0.013 0.38

ARAP3
0.08
0.04
0
-1000 0 1000
3.2e-05 0.17

WDR3
0.2
0.1
0
-1000 0 1000
0.0076 0.38

GALK1
0.2
0.1
0
-1000 0 1000
0.0028 0.39

RHOG
0.1
0.05
0
-1000 0 1000
0.0013 0.27

MGAT3
0.12
0.06
0
-1000 0 1000
0.00062 0.35

HSCB
0.16
0.08
0
-1000 0 1000
0.012 0.4

DNASE2
0.08
0.04
0
-1000 0 1000
8.2e-05 0.27

PRKD3
0.2
0.1
0
-1000 0 1000
0.0023 0.33

MAP4K2
0.06
0.03
0
-1000 0 1000
6.7e-05 0.32

AGL
0.16
0.08
0
-1000 0 1000
0.0015 0.4

ANGPTL4
0.1
0.05
0
-1000 0 1000
0.00016 0.16

COG5
0.2
0.1
0
-1000 0 1000
0.015 0.39

RNF20
0.16
0.08
0
-1000 0 1000
0.0047 0.46

LMBRD1
0.12
0.06
0
-1000 0 1000
0.002 0.28

FHIP1A
0.16
0.08
0
-1000 0 1000
0.0011 0.3

HIRA
0.2
0.1
0
-1000 0 1000
0.0014 0.28

PIK3R2
0.12
0.06
0
-1000 0 1000
0.0025 0.28

ADAMTS7
0.12
0.06
0
-1000 0 1000
0.00018 0.19

ANKRD33B
0.12
0.06
0
-1000 0 1000
2.2e-05 0.21

LNCRNA-IUR
0.08
0.04
0
-1000 0 1000
2.6e-05 0.16

DHRS7B
0.1
0.05
0
-1000 0 1000
0.0016 0.3

TMUB2
0.16
0.08
0
-1000 0 1000
0.0086 0.39

PPM1K
0.05
0.025
0
-1000 0 1000
1.2e-05 0.23

TRAPPC11
0.12
0.06
0
-1000 0 1000
0.00094 0.33

HHAT
0.08
0.04
0
-1000 0 1000
8.1e-05 0.22

ZNF821
0.16
0.08
0
-1000 0 1000
0.0016 0.34

SSX2IP
0.2
0.1
0
-1000 0 1000
0.00022 0.28

SCFD2
0.1
0.05
0
-1000 0 1000
8.8e-05 0.26

AIFM1
0.16
0.08
0
-1000 0 1000
0.0019 0.43

SPECC1L-ADORA2A
0.06
0.03
0
-1000 0 1000
1.3e-05 0.17

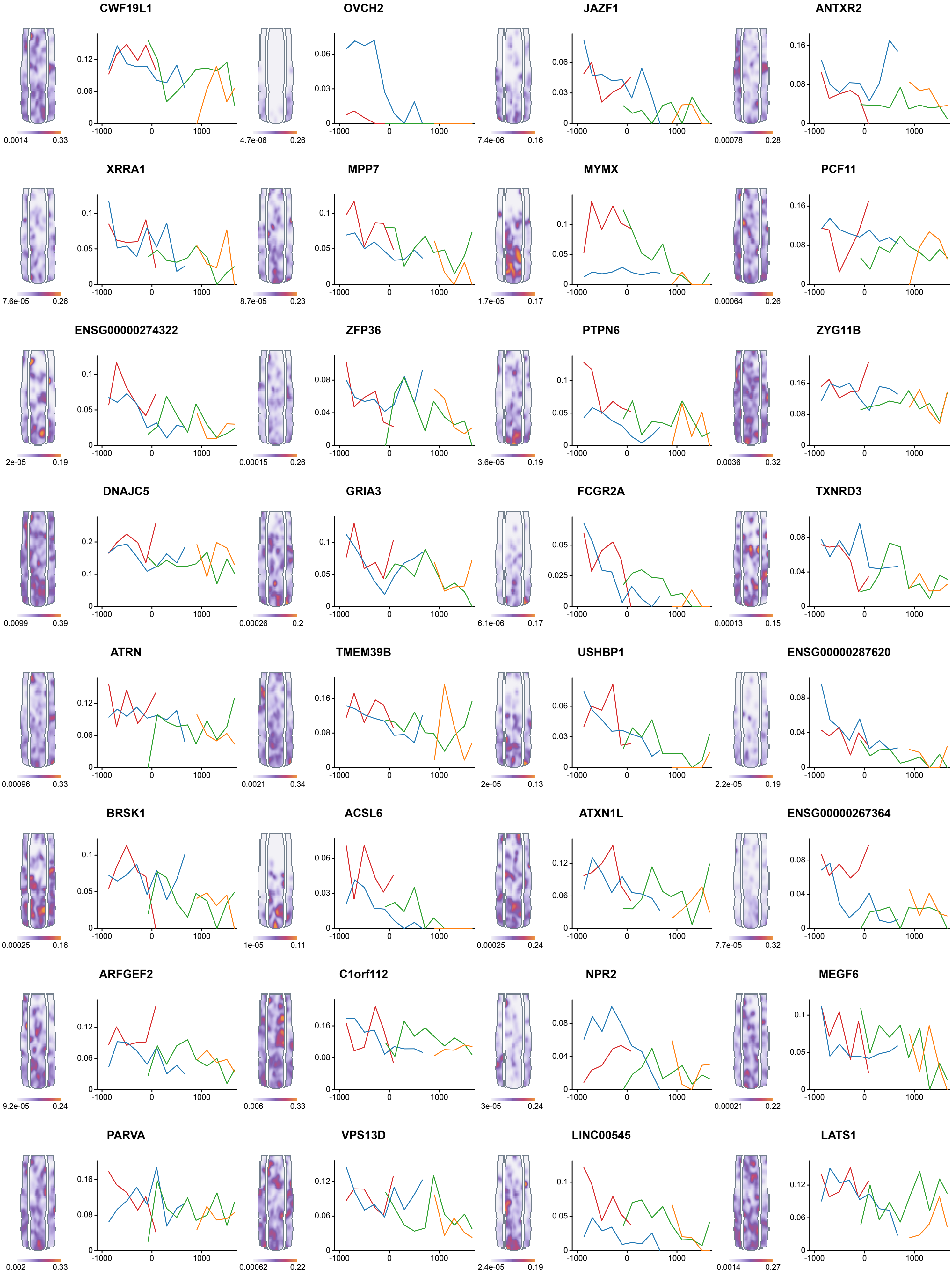

CWF19L1
0.12 0.06 0
-1000 0 1000
0.0014 0.33
OVCH2
0.06 0.03 0
-1000 0 1000
4.7e-06 0.26
JAZF1
0.06 0.03 0
-1000 0 1000
7.4e-06 0.16
ANTXR2
0.16 0.08 0
-1000 0 1000
0.00078 0.28
XRRA1
0.1 0.05 0
-1000 0 1000
7.6e-05 0.26
MPP7
0.1 0.05 0
-1000 0 1000
8.7e-05 0.23
MYMX
0.1 0.05 0
-1000 0 1000
1.7e-05 0.17
PCF11
0.16 0.08 0
-1000 0 1000
0.00064 0.26
ENSG00000274322
0.1 0.05 0
-1000 0 1000
2e-05 0.19
ZFP36
0.08 0.04 0
-1000 0 1000
0.00015 0.26
PTPN6
0.1 0.05 0
-1000 0 1000
3.6e-05 0.19
ZYG11B
0.16 0.08 0
-1000 0 1000
0.0036 0.32
DNAJC5
0.2 0.1 0
-1000 0 1000
0.0099 0.39
GRIA3
0.1 0.05 0
-1000 0 1000
0.00026 0.2
FCGR2A
0.05 0.025 0
-1000 0 1000
6.1e-06 0.17
TXNRD3
0.08 0.04 0
-1000 0 1000
0.00013 0.15
ATRN
0.12 0.06 0
-1000 0 1000
0.00096 0.33
TMEM39B
0.16 0.08 0
-1000 0 1000
0.0021 0.34
USHBP1
0.06 0.03 0
-1000 0 1000
2e-05 0.13
ENSG00000287620
0.08 0.04 0
-1000 0 1000
2.2e-05 0.19
BRSK1
0.1 0.05 0
-1000 0 1000
0.00025 0.16
ACSL6
0.06 0.03 0
-1000 0 1000
1e-05 0.11
ATXN1L
0.12 0.06 0
-1000 0 1000
0.00025 0.24
ENSG00000267364
0.08 0.04 0
-1000 0 1000
7.7e-05 0.32
ARFGEF2
0.12 0.06 0
-1000 0 1000
9.2e-05 0.24
C1orf112
0.16 0.08 0
-1000 0 1000
0.006 0.33
NPR2
0.08 0.04 0
-1000 0 1000
3e-05 0.24
MEGF6
0.1 0.05 0
-1000 0 1000
0.00021 0.22
PARVA
0.16 0.08 0
-1000 0 1000
0.002 0.33
VPS13D
0.12 0.06 0
-1000 0 1000
0.00062 0.22
LINC00545
0.1 0.05 0
-1000 0 1000
2.4e-05 0.19
LATS1
0.12 0.06 0
-1000 0 1000
0.0014 0.27

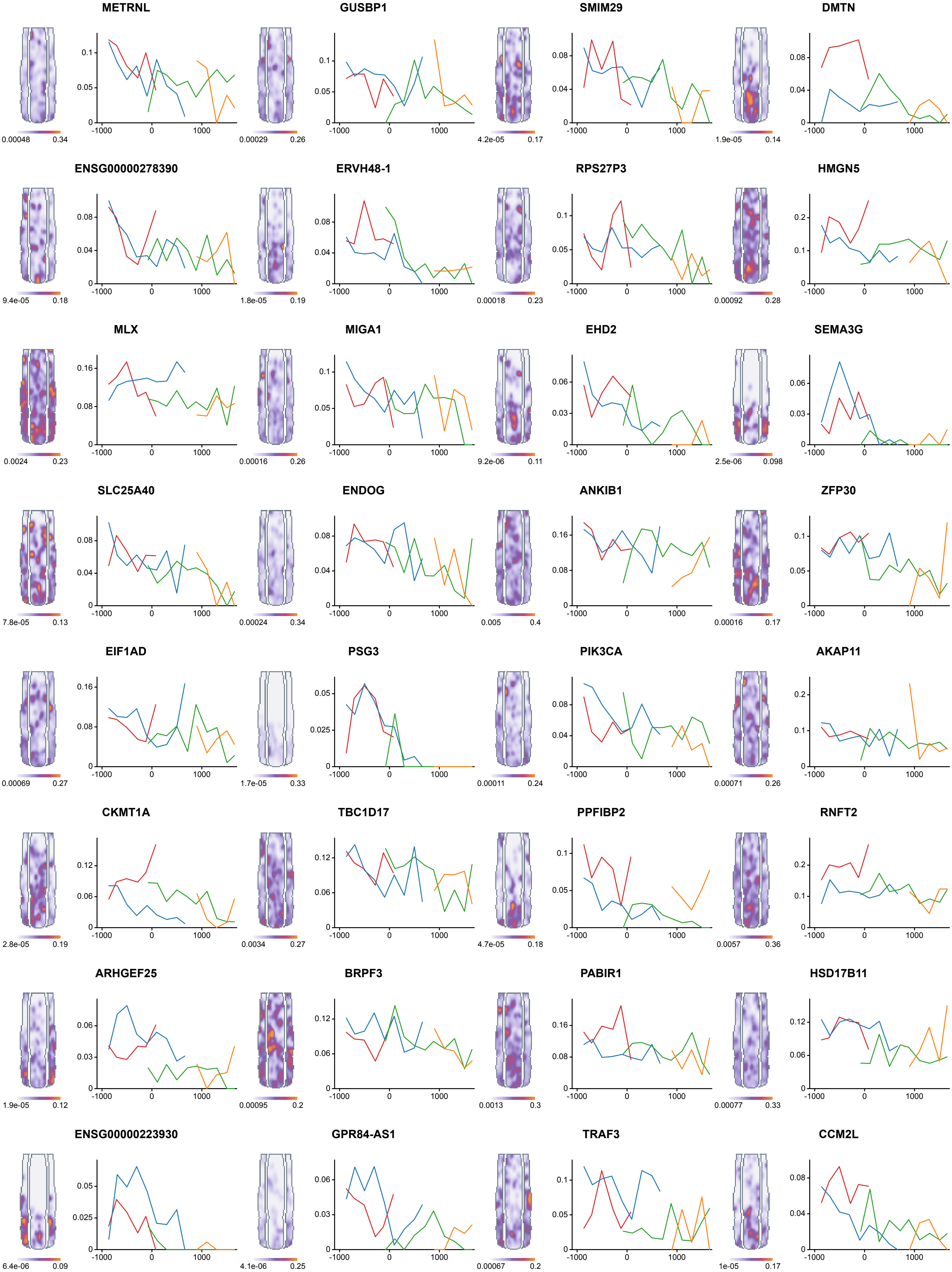

METRNL
0.1
0.05
0
-1000 0 1000
0.00048 0.34
GUSBP1
0.1
0.05
0
-1000 0 1000
0.00029 0.26
SMIM29
0.08
0.04
0
-1000 0 1000
4.2e-05 0.17
DMTN
0.08
0.04
0
-1000 0 1000
1.9e-05 0.14
ENSG00000278390
0.08
0.04
0
-1000 0 1000
9.4e-05 0.18
ERVH48-1
0.08
0.04
0
-1000 0 1000
1.8e-05 0.19
RPS27P3
0.1
0.05
0
-1000 0 1000
0.00018 0.23
HMGN5
0.2
0.1
0
-1000 0 1000
0.00092 0.28
MLX
0.16
0.08
0
-1000 0 1000
0.0024 0.23
MIGA1
0.1
0.05
0
-1000 0 1000
0.00016 0.26
EHD2
0.06
0.03
0
-1000 0 1000
9.2e-06 0.11
SEMA3G
0.06
0.03
0
-1000 0 1000
2.5e-06 0.098
SLC25A40
0.08
0.04
0
-1000 0 1000
7.8e-05 0.13
ENDOG
0.08
0.04
0
-1000 0 1000
0.00024 0.34
ANKIB1
0.16
0.08
0
-1000 0 1000
0.005 0.4
ZFP30
0.1
0.05
0
-1000 0 1000
0.00016 0.17
EIF1AD
0.16
0.08
0
-1000 0 1000
0.00069 0.27
PSG3
0.05
0.025
0
-1000 0 1000
1.7e-05 0.33
PIK3CA
0.08
0.04
0
-1000 0 1000
0.00011 0.24
AKAP11
0.2
0.1
0
-1000 0 1000
0.00071 0.26
CKMT1A
0.12
0.06
0
-1000 0 1000
2.8e-05 0.19
TBC1D17
0.12
0.06
0
-1000 0 1000
0.0034 0.27
PPFIBP2
0.1
0.05
0
-1000 0 1000
4.7e-05 0.18
RNFT2
0.2
0.1
0
-1000 0 1000
0.0057 0.36
ARHGEF25
0.06
0.03
0
-1000 0 1000
1.9e-05 0.12
BRPF3
0.12
0.06
0
-1000 0 1000
0.00095 0.2
PABIR1
0.16
0.08
0
-1000 0 1000
0.0013 0.3
HSD17B11
0.12
0.06
0
-1000 0 1000
0.00077 0.33
ENSG00000223930
0.05
0.025
0
-1000 0 1000
6.4e-06 0.09
GPR84-AS1
0.06
0.03
0
-1000 0 1000
4.1e-06 0.25
TRAF3
0.1
0.05
0
-1000 0 1000
0.00067 0.2
CCM2L
0.08
0.04
0
-1000 0 1000
1e-05 0.17

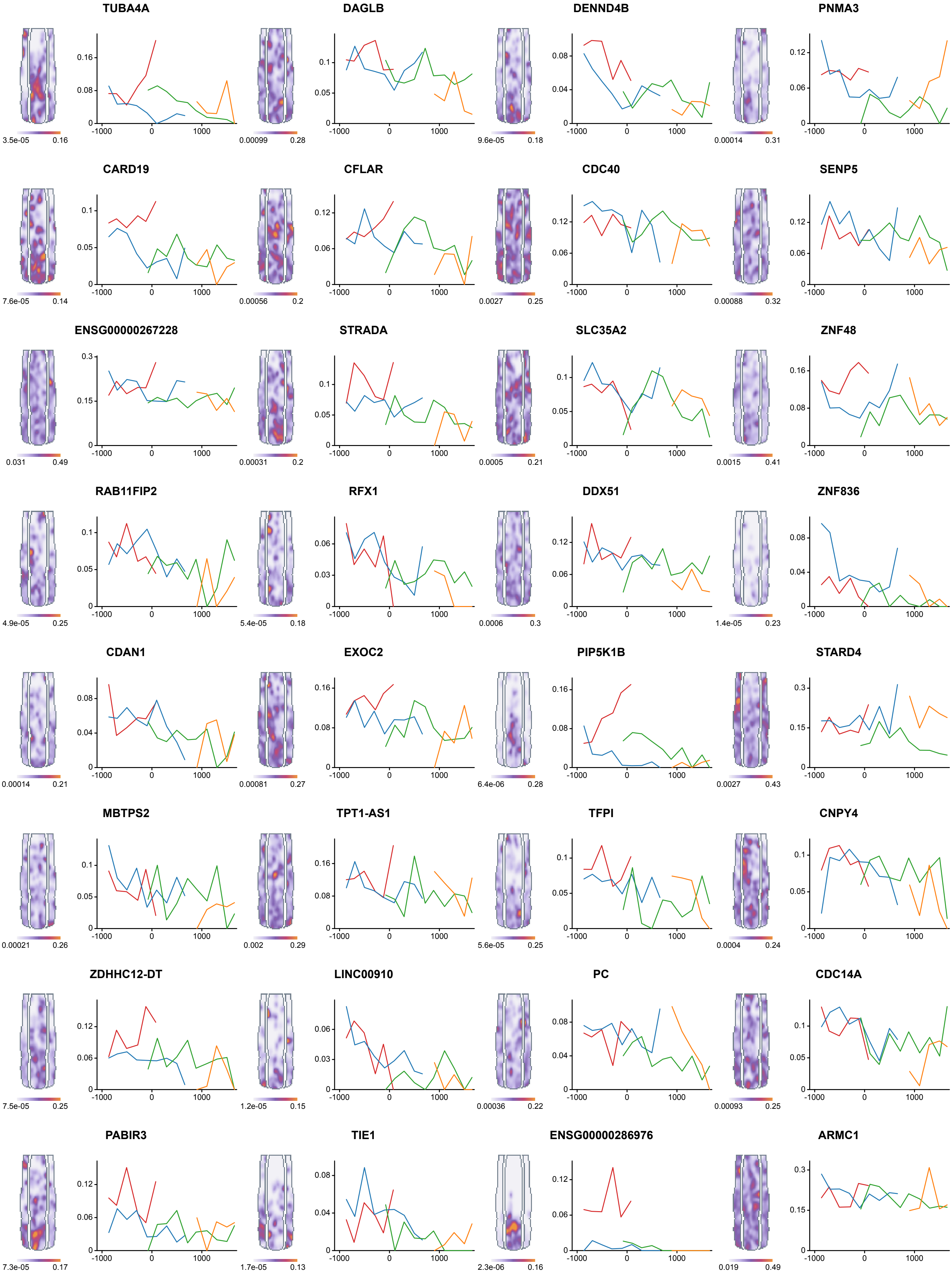

TUBA4A
0.16 0.08 0
-1000 0 1000
3.5e-05 0.16
DAGLB
0.1 0.05 0
-1000 0 1000
0.00099 0.28
DENND4B
0.08 0.04 0
-1000 0 1000
9.6e-05 0.18
PNMA3
0.12 0.06 0
-1000 0 1000
0.00014 0.31
CARD19
0.1 0.05 0
-1000 0 1000
7.6e-05 0.14
CFLAR
0.12 0.06 0
-1000 0 1000
0.00056 0.2
CDC40
0.12 0.06 0
-1000 0 1000
0.0027 0.25
SENP5
0.12 0.06 0
-1000 0 1000
0.00088 0.32
ENSG00000267228
0.3 0.15 0
-1000 0 1000
0.031 0.49
STRADA
0.1 0.05 0
-1000 0 1000
0.00031 0.2
SLC35A2
0.1 0.05 0
-1000 0 1000
0.0005 0.21
ZNF48
0.16 0.08 0
-1000 0 1000
0.0015 0.41
RAB11FIP2
0.1 0.05 0
-1000 0 1000
4.9e-05 0.25
RFX1
0.06 0.03 0
-1000 0 1000
5.4e-05 0.18
DDX51
0.12 0.06 0
-1000 0 1000
0.0006 0.3
ZNF836
0.08 0.04 0
-1000 0 1000
1.4e-05 0.23
CDAN1
0.08 0.04 0
-1000 0 1000
0.00014 0.21
EXOC2
0.16 0.08 0
-1000 0 1000
0.00081 0.27
PIP5K1B
0.16 0.08 0
-1000 0 1000
6.4e-06 0.28
STARD4
0.3 0.15 0
-1000 0 1000
0.0027 0.43
MBTPS2
0.1 0.05 0
-1000 0 1000
0.00021 0.26
TPT1-AS1
0.16 0.08 0
-1000 0 1000
0.002 0.29
TFPI
0.1 0.05 0
-1000 0 1000
5.6e-05 0.25
CNPY4
0.1 0.05 0
-1000 0 1000
0.0004 0.24
ZDHHC12-DT
0.12 0.06 0
-1000 0 1000
7.5e-05 0.25
LINC00910
0.06 0.03 0
-1000 0 1000
1.2e-05 0.15
PC
0.08 0.04 0
-1000 0 1000
0.00036 0.22
CDC14A
0.1 0.05 0
-1000 0 1000
0.00093 0.25
PABIR3
0.12 0.06 0
-1000 0 1000
7.3e-05 0.17
TIE1
0.08 0.04 0
-1000 0 1000
1.7e-05 0.13
ENSG00000286976
0.12 0.06 0
-1000 0 1000
2.3e-06 0.16
ARMC1
0.3 0.15 0
-1000 0 1000
0.019 0.49

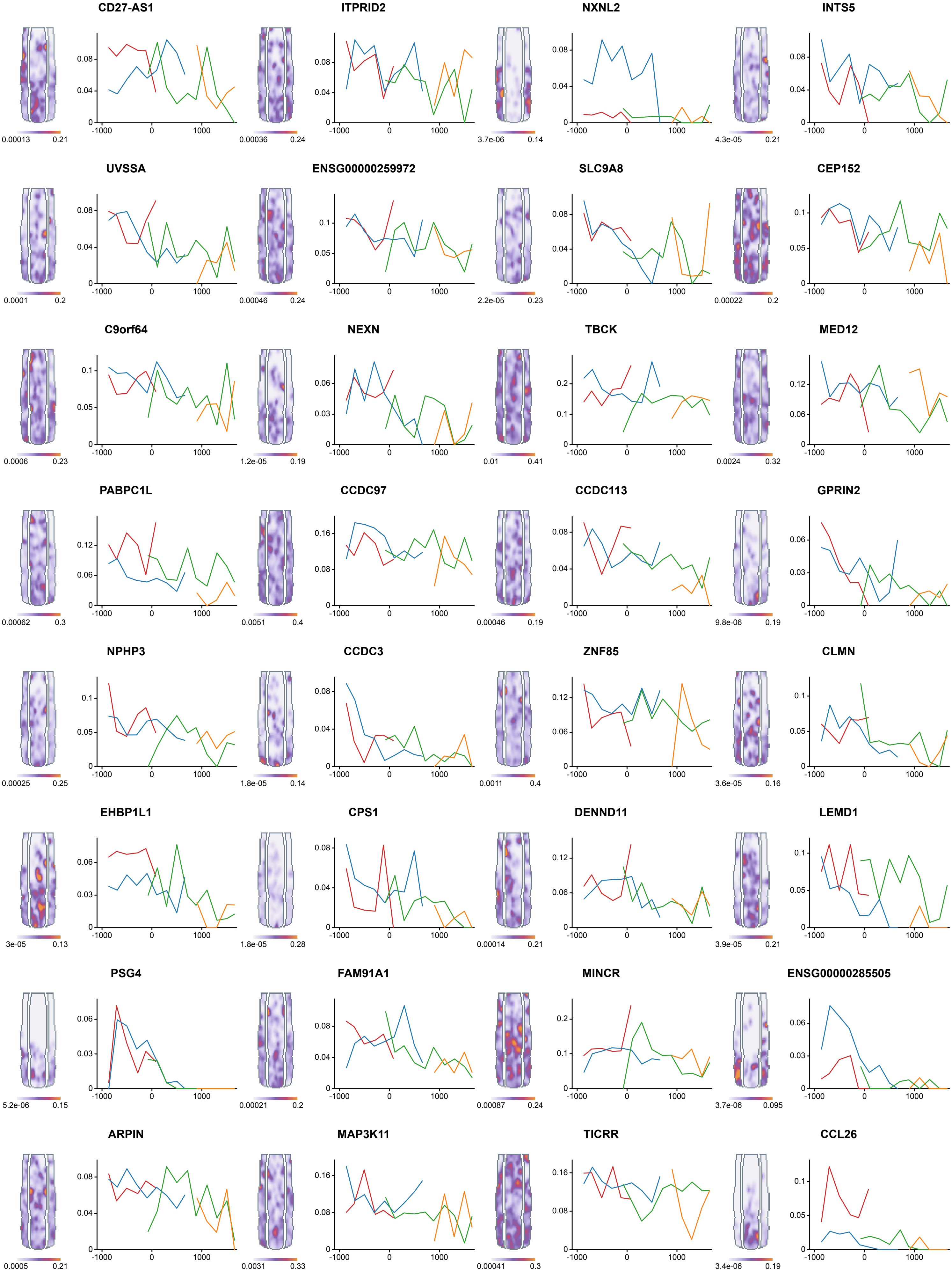

CD27-AS1
0.00013 0.21
0 0.04 0.08
-1000 0 1000
ITPRID2
0.00036 0.24
0 0.04 0.08
-1000 0 1000
NXNL2
3.7e-06 0.14
0 0.04 0.08
-1000 0 1000
INTS5
4.3e-05 0.21
0 0.04 0.08
-1000 0 1000
UVSSA
0.0001 0.2
0 0.04 0.08
-1000 0 1000
ENSG00000259972
0.00046 0.24
0 0.05 0.1
-1000 0 1000
SLC9A8
2.2e-05 0.23
0 0.04 0.08
-1000 0 1000
CEP152
0.00022 0.2
0 0.05 0.1
-1000 0 1000
C9orf64
0.0006 0.23
0 0.05 0.1
-1000 0 1000
NEXN
1.2e-05 0.19
0 0.03 0.06
-1000 0 1000
TBCK
0.01 0.41
0 0.1 0.2
-1000 0 1000
MED12
0.0024 0.32
0 0.06 0.12
-1000 0 1000
PABPC1L
0.00062 0.3
0 0.06 0.12
-1000 0 1000
CCDC97
0.0051 0.4
0 0.08 0.16
-1000 0 1000
CCDC113
0.00046 0.19
0 0.04 0.08
-1000 0 1000
GPRIN2
9.8e-06 0.19
0 0.03 0.06
-1000 0 1000
NPHP3
0.00025 0.25
0 0.05 0.1
-1000 0 1000
CCDC3
1.8e-05 0.14
0 0.04 0.08
-1000 0 1000
ZNF85
0.0011 0.4
0 0.06 0.12
-1000 0 1000
CLMN
3.6e-05 0.16
0 0.05 0.1
-1000 0 1000
EHBP1L1
3e-05 0.13
0 0.03 0.06
-1000 0 1000
CPS1
1.8e-05 0.28
0 0.04 0.08
-1000 0 1000
DENND11
0.00014 0.21
0 0.06 0.12
-1000 0 1000
LEMD1
3.9e-05 0.21
0 0.05 0.1
-1000 0 1000
PSG4
5.2e-06 0.15
0 0.03 0.06
-1000 0 1000
FAM91A1
0.00021 0.2
0 0.04 0.08
-1000 0 1000
MINCR
0.00087 0.24
0 0.1 0.2
-1000 0 1000
ENSG00000285505
3.7e-06 0.095
0 0.03 0.06
-1000 0 1000
ARPIN
0.0005 0.21
0 0.04 0.08
-1000 0 1000
MAP3K11
0.0031 0.33
0 0.08 0.16
-1000 0 1000
TICRR
0.00041 0.3
0 0.08 0.16
-1000 0 1000
CCL26
3.4e-06 0.19
0 0.05 0.1
-1000 0 1000

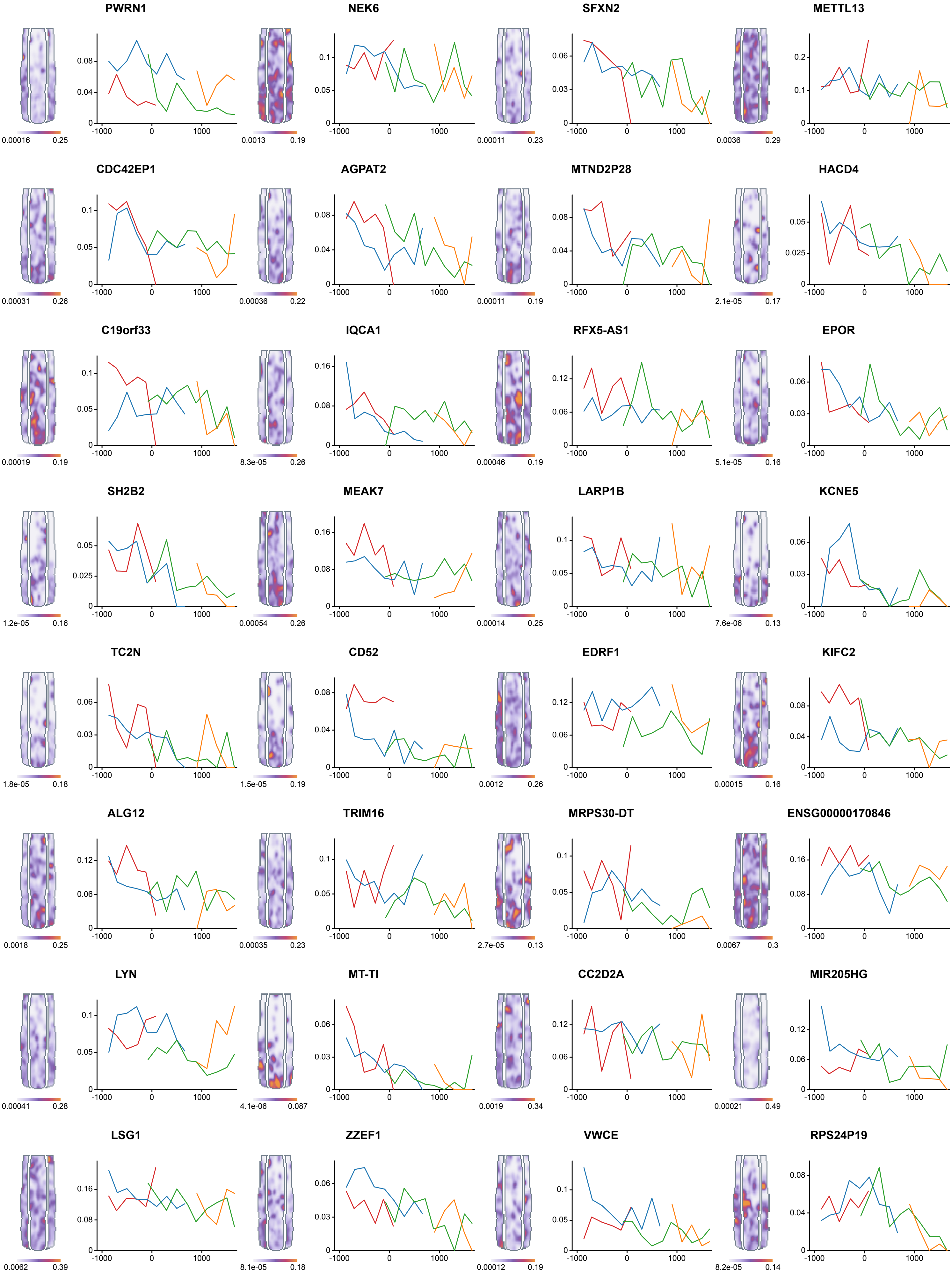

PWRN1
0.08 0.04 0
-1000 0 1000
0.00016 0.25
NEK6
0.1 0.05 0
-1000 0 1000
0.0013 0.19
SFXN2
0.06 0.03 0
-1000 0 1000
0.00011 0.23
METTL13
0.2 0.1 0
-1000 0 1000
0.0036 0.29
CDC42EP1
0.1 0.05 0
-1000 0 1000
0.00031 0.26
AGPAT2
0.08 0.04 0
-1000 0 1000
0.00036 0.22
MTND2P28
0.08 0.04 0
-1000 0 1000
0.00011 0.19
HACD4
0.05 0.025 0
-1000 0 1000
2.1e-05 0.17
C19orf33
0.1 0.05 0
-1000 0 1000
0.00019 0.19
IQCA1
0.16 0.08 0
-1000 0 1000
8.3e-05 0.26
RFX5-AS1
0.12 0.06 0
-1000 0 1000
0.00046 0.19
EPOR
0.06 0.03 0
-1000 0 1000
5.1e-05 0.16
SH2B2
0.05 0.025 0
-1000 0 1000
1.2e-05 0.16
MEAK7
0.16 0.08 0
-1000 0 1000
0.00054 0.26
LARP1B
0.1 0.05 0
-1000 0 1000
0.00014 0.25
KCNE5
0.06 0.03 0
-1000 0 1000
7.6e-06 0.13
TC2N
0.06 0.03 0
-1000 0 1000
1.8e-05 0.18
CD52
0.08 0.04 0
-1000 0 1000
1.5e-05 0.19
EDRF1
0.12 0.06 0
-1000 0 1000
0.0012 0.26
KIFC2
0.08 0.04 0
-1000 0 1000
0.00015 0.16
ALG12
0.12 0.06 0
-1000 0 1000
0.0018 0.25
TRIM16
0.1 0.05 0
-1000 0 1000
0.00035 0.23
MRPS30-DT
0.1 0.05 0
-1000 0 1000
2.7e-05 0.13
ENSG00000170846
0.16 0.08 0
-1000 0 1000
0.0067 0.3
LYN
0.1 0.05 0
-1000 0 1000
0.00041 0.28
MT-TI
0.06 0.03 0
-1000 0 1000
4.1e-06 0.087
CC2D2A
0.12 0.06 0
-1000 0 1000
0.0019 0.34
MIR205HG
0.12 0.06 0
-1000 0 1000
0.00021 0.49
LSG1
0.16 0.08 0
-1000 0 1000
0.0062 0.39
ZZEF1
0.06 0.03 0
-1000 0 1000
8.1e-05 0.18
VWCE
0.1 0.05 0
-1000 0 1000
0.00012 0.19
RPS24P19
0.08 0.04 0
-1000 0 1000
8.2e-05 0.14

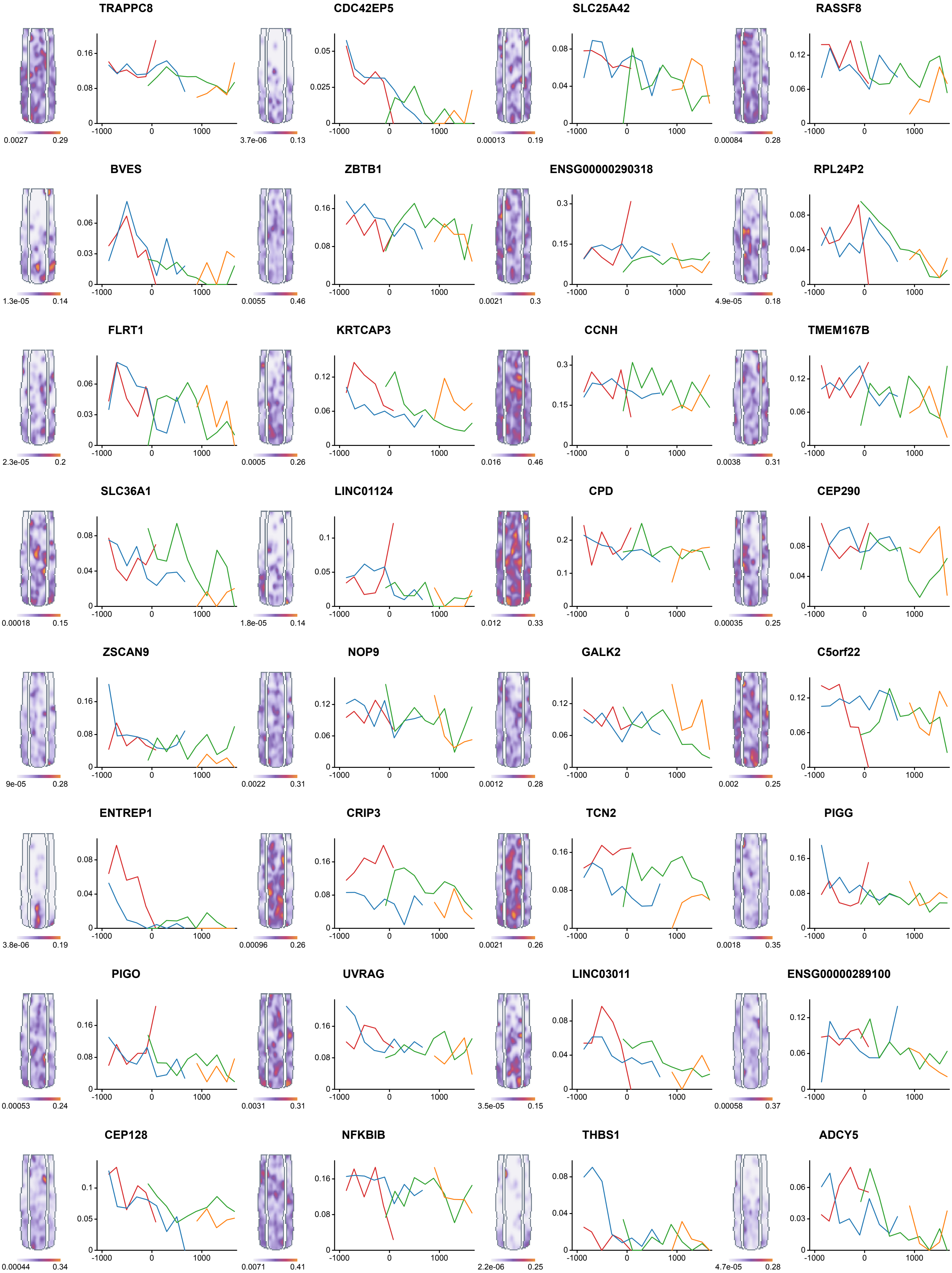

TRAPPC8
0.16
0.08
0
-1000 0 1000
0.0027 0.29

CDC42EP5
0.05
0.025
0
-1000 0 1000
3.7e-06 0.13

SLC25A42
0.08
0.04
0
-1000 0 1000
0.00013 0.19

RASSF8
0.12
0.06
0
-1000 0 1000
0.00084 0.28

BVES
0.06
0.03
0
-1000 0 1000
1.3e-05 0.14

ZBTB1
0.16
0.08
0
-1000 0 1000
0.0055 0.46

ENSG00000290318
0.3
0.15
0
-1000 0 1000
0.0021 0.3

RPL24P2
0.08
0.04
0
-1000 0 1000
4.9e-05 0.18

FLRT1
0.06
0.03
0
-1000 0 1000
2.3e-05 0.2

KRTCAP3
0.12
0.06
0
-1000 0 1000
0.0005 0.26

CCNH
0.3
0.15
0
-1000 0 1000
0.016 0.46

TMEM167B
0.12
0.06
0
-1000 0 1000
0.0038 0.31

SLC36A1
0.08
0.04
0
-1000 0 1000
0.00018 0.15

LINC01124
0.1
0.05
0
-1000 0 1000
1.8e-05 0.14

CPD
0.2
0.1
0
-1000 0 1000
0.012 0.33

CEP290
0.08
0.04
0
-1000 0 1000
0.00035 0.25

ZSCAN9
0.16
0.08
0
-1000 0 1000
9e-05 0.28

NOP9
0.12
0.06
0
-1000 0 1000
0.0022 0.31

GALK2
0.12
0.06
0
-1000 0 1000
0.0012 0.28

C5orf22
0.12
0.06
0
-1000 0 1000
0.002 0.25

ENTREP1
0.08
0.04
0
-1000 0 1000
3.8e-06 0.19

CRIP3
0.16
0.08
0
-1000 0 1000
0.00096 0.26

TCN2
0.16
0.08
0
-1000 0 1000
0.0021 0.26

PIGG
0.16
0.08
0
-1000 0 1000
0.0018 0.35

PIGO
0.16
0.08
0
-1000 0 1000
0.00053 0.24

UVRAG
0.16
0.08
0
-1000 0 1000
0.0031 0.31

LINC03011
0.08
0.04
0
-1000 0 1000
3.5e-05 0.15

ENSG00000289100
0.12
0.06
0
-1000 0 1000
0.00058 0.37

CEP128
0.1
0.05
0
-1000 0 1000
0.00044 0.34

NFKBIB
0.16
0.08
0
-1000 0 1000
0.0071 0.41

THBS1
0.08
0.04
0
-1000 0 1000
2.2e-06 0.25

ADCY5
0.06
0.03
0
-1000 0 1000
4.7e-05 0.28

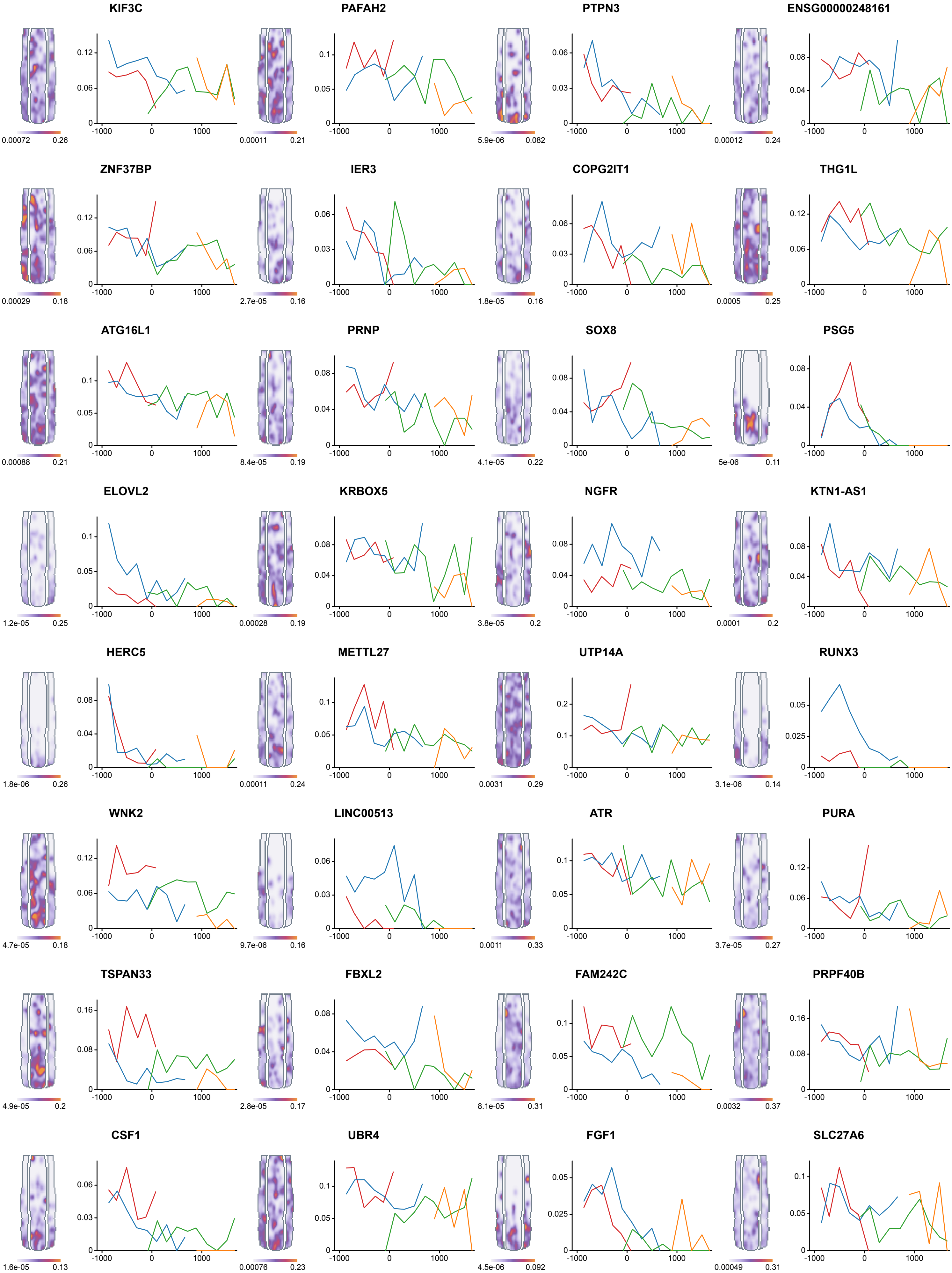

KIF3C
0.12 0.06 0
-1000 0 1000
0.00072 0.26
PAFAH2
0.1 0.05 0
-1000 0 1000
0.00011 0.21
PTPN3
0.06 0.03 0
-1000 0 1000
5.9e-06 0.082
ENSG00000248161
0.08 0.04 0
-1000 0 1000
0.00012 0.24
ZNF37BP
0.12 0.06 0
-1000 0 1000
0.00029 0.18
IER3
0.06 0.03 0
-1000 0 1000
2.7e-05 0.16
COPG2IT1
0.06 0.03 0
-1000 0 1000
1.8e-05 0.16
THG1L
0.12 0.06 0
-1000 0 1000
0.0005 0.25
ATG16L1
0.1 0.05 0
-1000 0 1000
0.00088 0.21
PRNP
0.08 0.04 0
-1000 0 1000
8.4e-05 0.19
SOX8
0.08 0.04 0
-1000 0 1000
4.1e-05 0.22
PSG5
0.08 0.04 0
-1000 0 1000
5e-06 0.11
ELOVL2
0.1 0.05 0
-1000 0 1000
1.2e-05 0.25
KRBOX5
0.08 0.04 0
-1000 0 1000
0.00028 0.19
NGFR
0.08 0.04 0
-1000 0 1000
3.8e-05 0.2
KTN1-AS1
0.08 0.04 0
-1000 0 1000
0.0001 0.2
HERC5
0.08 0.04 0
-1000 0 1000
1.8e-06 0.26
METTL27
0.1 0.05 0
-1000 0 1000
0.00011 0.24
UTP14A
0.2 0.1 0
-1000 0 1000
0.0031 0.29
RUNX3
0.05 0.025 0
-1000 0 1000
3.1e-06 0.14
WNK2
0.12 0.06 0
-1000 0 1000
4.7e-05 0.18
LINC00513
0.06 0.03 0
-1000 0 1000
9.7e-06 0.16
ATR
0.1 0.05 0
-1000 0 1000
0.0011 0.33
PURA
0.12 0.06 0
-1000 0 1000
3.7e-05 0.27
TSPAN33
0.16 0.08 0
-1000 0 1000
4.9e-05 0.2
FBXL2
0.08 0.04 0
-1000 0 1000
2.8e-05 0.17
FAM242C
0.1 0.05 0
-1000 0 1000
8.1e-05 0.31
PRPF40B
0.16 0.08 0
-1000 0 1000
0.0032 0.37
CSF1
0.06 0.03 0
-1000 0 1000
1.6e-05 0.13
UBR4
0.1 0.05 0
-1000 0 1000
0.00076 0.23
FGF1
0.05 0.025 0
-1000 0 1000
4.5e-06 0.092
SLC27A6
0.1 0.05 0
-1000 0 1000
0.00049 0.31

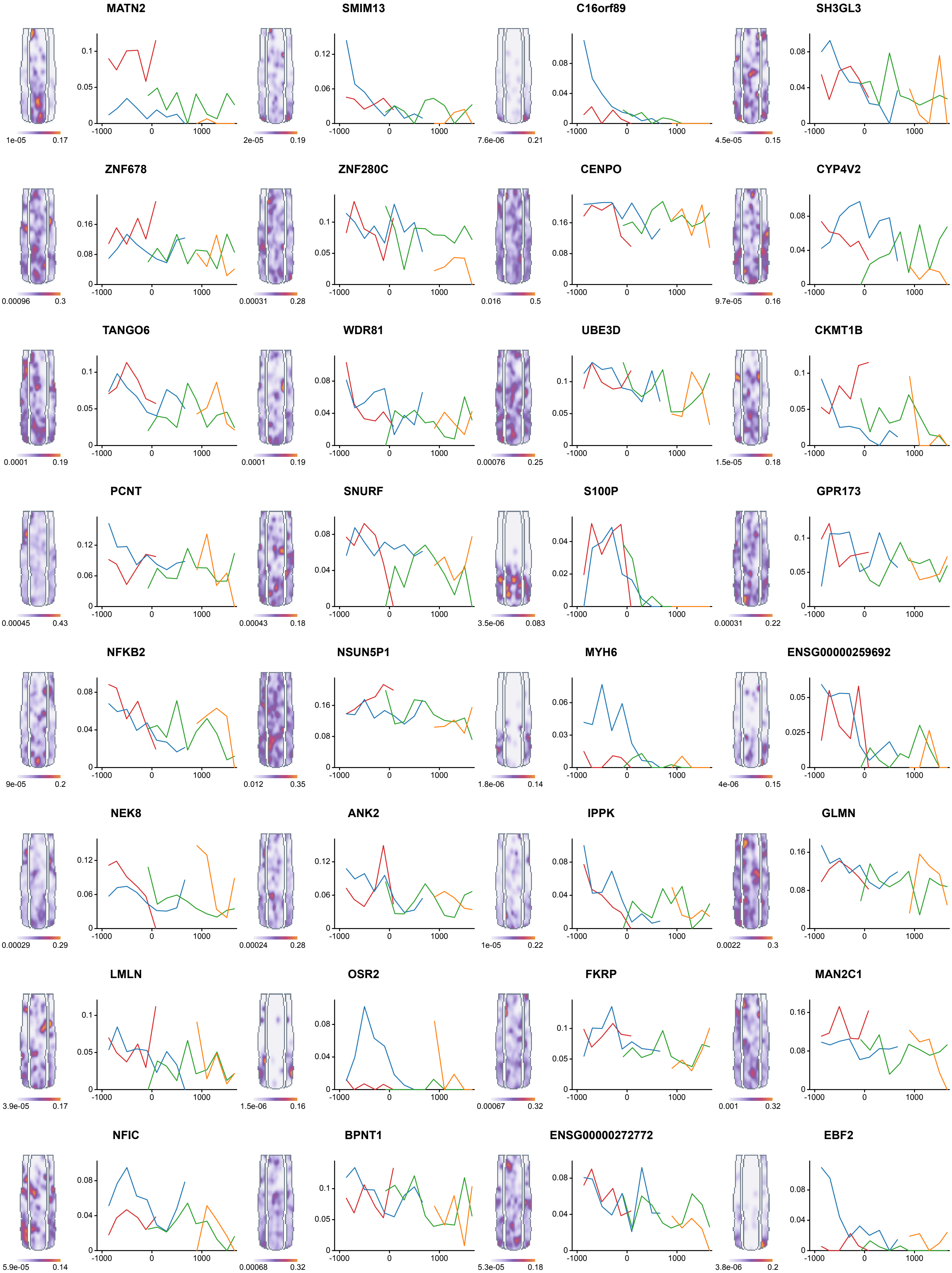

MATN2
0.1
0.05
0
-1000 0 1000
1e-05 0.17

SMIM13
0.12
0.06
0
-1000 0 1000
2e-05 0.19

C16orf89
0.08
0.04
0
-1000 0 1000
7.6e-06 0.21

SH3GL3
0.08
0.04
0
-1000 0 1000
4.5e-05 0.15

ZNF678
0.16
0.08
0
-1000 0 1000
0.00096 0.3

ZNF280C
0.1
0.05
0
-1000 0 1000
0.00031 0.28

CENPO
0.16
0.08
0
-1000 0 1000
0.016 0.5

CYP4V2
0.08
0.04
0
-1000 0 1000
9.7e-05 0.16

TANGO6
0.1
0.05
0
-1000 0 1000
0.0001 0.19

WDR81
0.08
0.04
0
-1000 0 1000
0.0001 0.19

UBE3D
0.1
0.05
0
-1000 0 1000
0.00076 0.25

CKMT1B
0.1
0.05
0
-1000 0 1000
1.5e-05 0.18

PCNT
0.12
0.06
0
-1000 0 1000
0.00045 0.43

SNURF
0.08
0.04
0
-1000 0 1000
0.00043 0.18

S100P
0.04
0.02
0
-1000 0 1000
3.5e-06 0.083

GPR173
0.1
0.05
0
-1000 0 1000
0.00031 0.22

NFKB2
0.08
0.04
0
-1000 0 1000
9e-05 0.2

NSUN5P1
0.16
0.08
0
-1000 0 1000
0.012 0.35

MYH6
0.06
0.03
0
-1000 0 1000
1.8e-06 0.14

ENSG00000259692
0.05
0.025
0
-1000 0 1000
4e-06 0.15

NEK8
0.12
0.06
0
-1000 0 1000
0.00029 0.29

ANK2
0.12
0.06
0
-1000 0 1000
0.00024 0.28

IPPK
0.08
0.04
0
-1000 0 1000
1e-05 0.22

GLMN
0.16
0.08
0
-1000 0 1000
0.0022 0.3

LMLN
0.1
0.05
0
-1000 0 1000
3.9e-05 0.17

OSR2
0.08
0.04
0
-1000 0 1000
1.5e-06 0.16

FKRP
0.1
0.05
0
-1000 0 1000
0.00067 0.32

MAN2C1
0.16
0.08
0
-1000 0 1000
0.001 0.32

NFIC
0.08
0.04
0
-1000 0 1000
5.9e-05 0.14

BPNT1
0.1
0.05
0
-1000 0 1000
0.00068 0.32

ENSG00000272772
0.08
0.04
0
-1000 0 1000
5.3e-05 0.18

EBF2
0.08
0.04
0
-1000 0 1000
3.8e-06 0.2

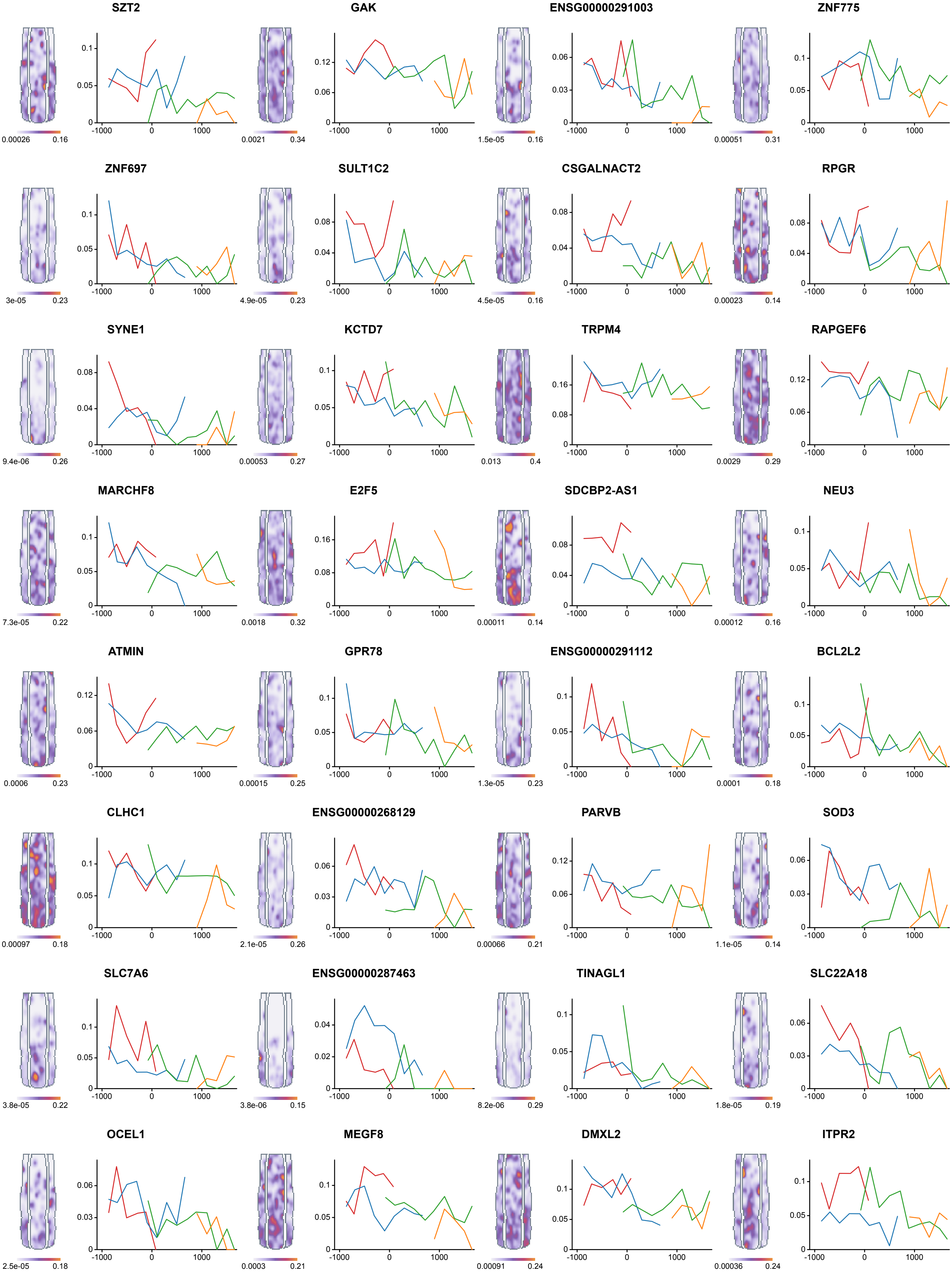

SZT2
0.1
0.05
0
-1000 0 1000
0.00026 0.16
GAK
0.12
0.06
0
-1000 0 1000
0.0021 0.34
ENSG00000291003
0.06
0.03
0
-1000 0 1000
1.5e-05 0.16
ZNF775
0.1
0.05
0
-1000 0 1000
0.00051 0.31
ZNF697
0.1
0.05
0
-1000 0 1000
3e-05 0.23
SULT1C2
0.08
0.04
0
-1000 0 1000
4.9e-05 0.23
CSGALNACT2
0.08
0.04
0
-1000 0 1000
4.5e-05 0.16
RPGR
0.08
0.04
0
-1000 0 1000
0.00023 0.14
SYNE1
0.08
0.04
0
-1000 0 1000
9.4e-06 0.26
KCTD7
0.1
0.05
0
-1000 0 1000
0.00053 0.27
TRPM4
0.16
0.08
0
-1000 0 1000
0.013 0.4
RAPGEF6
0.12
0.06
0
-1000 0 1000
0.0029 0.29
MARCHF8
0.1
0.05
0
-1000 0 1000
7.3e-05 0.22
E2F5
0.16
0.08
0
-1000 0 1000
0.0018 0.32
SDCBP2-AS1
0.08
0.04
0
-1000 0 1000
0.00011 0.14
NEU3
0.1
0.05
0
-1000 0 1000
0.00012 0.16
ATMIN
0.12
0.06
0
-1000 0 1000
0.0006 0.23
GPR78
0.1
0.05
0
-1000 0 1000
0.00015 0.25
ENSG00000291112
0.1
0.05
0
-1000 0 1000
1.3e-05 0.23
BCL2L2
0.1
0.05
0
-1000 0 1000
0.0001 0.18
CLHC1
0.1
0.05
0
-1000 0 1000
0.00097 0.18
ENSG00000268129
0.06
0.03
0
-1000 0 1000
2.1e-05 0.26
PARVB
0.12
0.06
0
-1000 0 1000
0.00066 0.21
SOD3
0.06
0.03
0
-1000 0 1000
1.1e-05 0.14
SLC7A6
0.1
0.05
0
-1000 0 1000
3.8e-05 0.22
ENSG00000287463
0.04
0.02
0
-1000 0 1000
3.8e-06 0.15
TINAGL1
0.1
0.05
0
-1000 0 1000
8.2e-06 0.29
SLC22A18
0.06
0.03
0
-1000 0 1000
1.8e-05 0.19
OCEL1
0.06
0.03
0
-1000 0 1000
2.5e-05 0.18
MEGF8
0.1
0.05
0
-1000 0 1000
0.0003 0.21
DMXL2
0.1
0.05
0
-1000 0 1000
0.00091 0.24
ITPR2
0.1
0.05
0
-1000 0 1000
0.00036 0.24

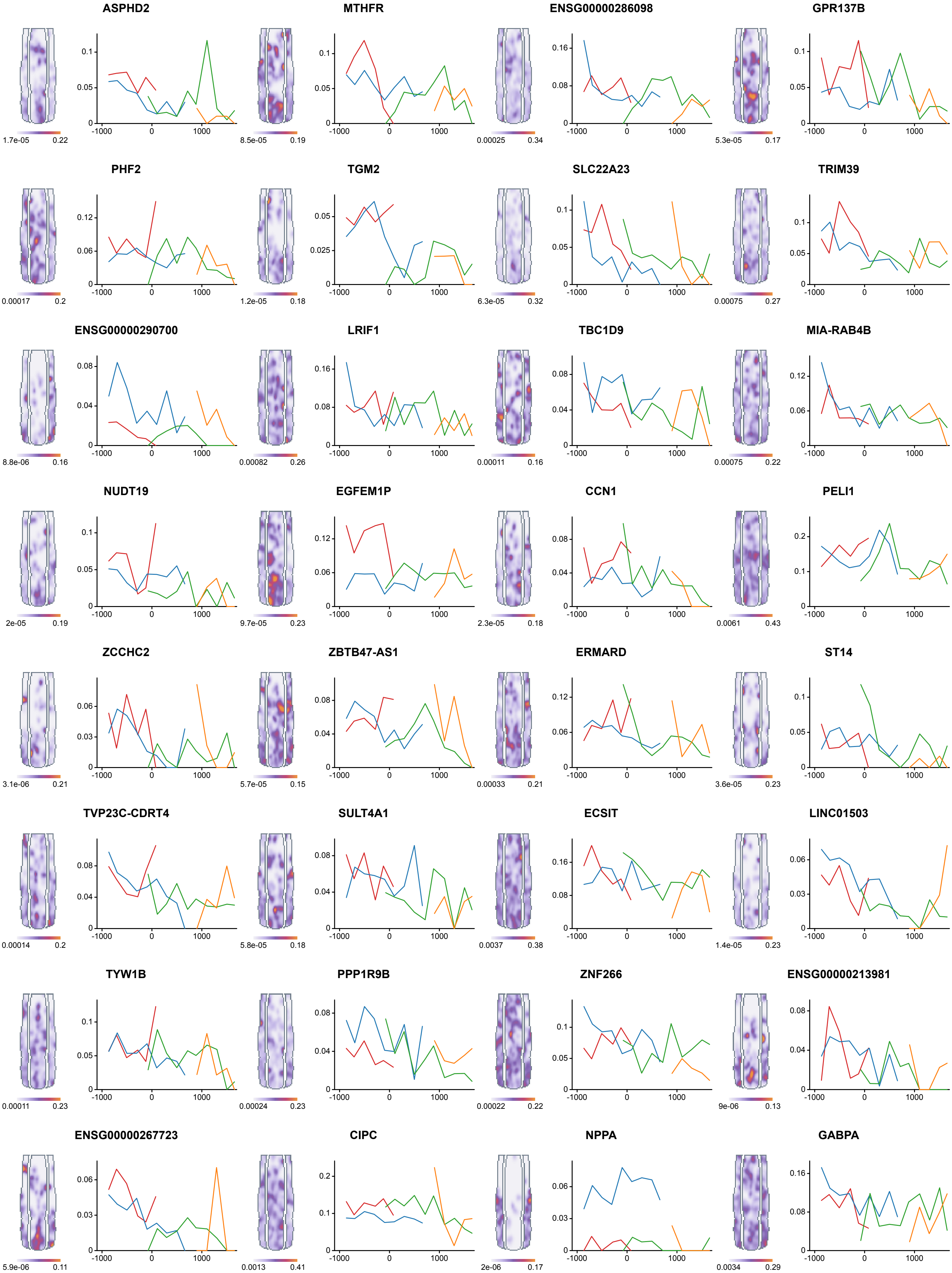

ASPHD2
0.1
0.05
0
-1000 0 1000
1.7e-05 0.22

MTHFR
0.1
0.05
0
-1000 0 1000
8.5e-05 0.19

ENSG00000286098
0.16
0.08
0
-1000 0 1000
0.00025 0.34

GPR137B
0.1
0.05
0
-1000 0 1000
5.3e-05 0.17

PHF2
0.12
0.06
0
-1000 0 1000
0.00017 0.2

TGM2
0.05
0.025
0
-1000 0 1000
1.2e-05 0.18

SLC22A23
0.1
0.05
0
-1000 0 1000
6.3e-05 0.32

TRIM39
0.1
0.05
0
-1000 0 1000
0.00075 0.27

ENSG00000290700
0.08
0.04
0
-1000 0 1000
8.8e-06 0.16

LRIF1
0.16
0.08
0
-1000 0 1000
0.00082 0.26

TBC1D9
0.08
0.04
0
-1000 0 1000
0.00011 0.16

MIA-RAB4B
0.12
0.06
0
-1000 0 1000
0.00075 0.22

NUDT19
0.1
0.05
0
-1000 0 1000
2e-05 0.19

EGFEM1P
0.12
0.06
0
-1000 0 1000
9.7e-05 0.23

CCN1
0.08
0.04
0
-1000 0 1000
2.3e-05 0.18

PELI1
0.2
0.1
0
-1000 0 1000
0.0061 0.43

ZCCHC2
0.06
0.03
0
-1000 0 1000
3.1e-06 0.21

ZBTB47-AS1
0.08
0.04
0
-1000 0 1000
5.7e-05 0.15

ERMARD
0.12
0.06
0
-1000 0 1000
0.00033 0.21

ST14
0.1
0.05
0
-1000 0 1000
3.6e-05 0.23

TVP23C-CDRT4
0.08
0.04
0
-1000 0 1000
0.00014 0.2

SULT4A1
0.08
0.04
0
-1000 0 1000
5.8e-05 0.18

ECSIT
0.16
0.08
0
-1000 0 1000
0.0037 0.38

LINC01503
0.06
0.03
0
-1000 0 1000
1.4e-05 0.23

TYW1B
0.1
0.05
0
-1000 0 1000
0.00011 0.23

PPP1R9B
0.08
0.04
0
-1000 0 1000
0.00024 0.23

ZNF266
0.1
0.05
0
-1000 0 1000
0.00022 0.22

ENSG00000213981
0.08
0.04
0
-1000 0 1000
9e-06 0.13

ENSG00000267723
0.06
0.03
0
-1000 0 1000
5.9e-06 0.11

CIPC
0.2
0.1
0
-1000 0 1000
0.0013 0.41

NPPA
0.06
0.03
0
-1000 0 1000
2e-06 0.17

GABPA
0.16
0.08
0
-1000 0 1000
0.0034 0.29

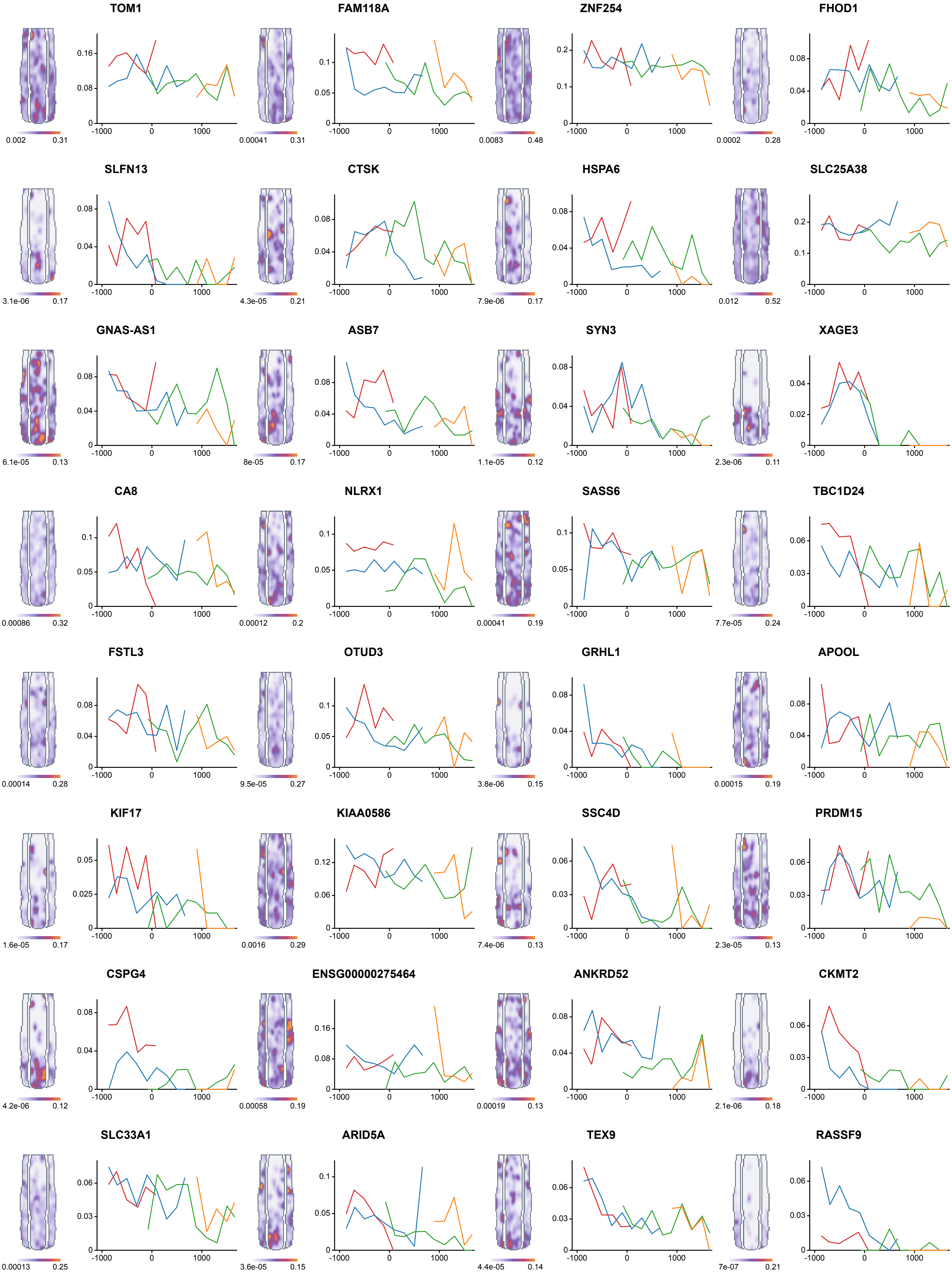

TOM1
0.16 0.08 0
-1000 0 1000
0.002 0.31
FAM118A
0.1 0.05 0
-1000 0 1000
0.00041 0.31
ZNF254
0.2 0.1 0
-1000 0 1000
0.0083 0.48
FHOD1
0.08 0.04 0
-1000 0 1000
0.0002 0.28
SLFN13
0.08 0.04 0
-1000 0 1000
3.1e-06 0.17
CTSK
0.08 0.04 0
-1000 0 1000
4.3e-05 0.21
HSPA6
0.08 0.04 0
-1000 0 1000
7.9e-06 0.17
SLC25A38
0.2 0.1 0
-1000 0 1000
0.012 0.52
GNAS-AS1
0.08 0.04 0
-1000 0 1000
6.1e-05 0.13
ASB7
0.08 0.04 0
-1000 0 1000
8e-05 0.17
SYN3
0.08 0.04 0
-1000 0 1000
1.1e-05 0.12
XAGE3
0.04 0.02 0
-1000 0 1000
2.3e-06 0.11
CA8
0.1 0.05 0
-1000 0 1000
0.00086 0.32
NLRX1
0.1 0.05 0
-1000 0 1000
0.00012 0.2
SASS6
0.1 0.05 0
-1000 0 1000
0.00041 0.19
TBC1D24
0.06 0.03 0
-1000 0 1000
7.7e-05 0.24
FSTL3
0.08 0.04 0
-1000 0 1000
0.00014 0.28
OTUD3
0.1 0.05 0
-1000 0 1000
9.5e-05 0.27
GRHL1
0.08 0.04 0
-1000 0 1000
3.8e-06 0.15
APOOL
0.08 0.04 0
-1000 0 1000
0.00015 0.19
KIF17
0.05 0.025 0
-1000 0 1000
1.6e-05 0.17
KIAA0586
0.12 0.06 0
-1000 0 1000
0.0016 0.29
SSC4D
0.06 0.03 0
-1000 0 1000
7.4e-06 0.13
PRDM15
0.06 0.03 0
-1000 0 1000
2.3e-05 0.13
CSPG4
0.08 0.04 0
-1000 0 1000
4.2e-06 0.12
ENSG00000275464
0.16 0.08 0
-1000 0 1000
0.00058 0.19
ANKRD52
0.08 0.04 0
-1000 0 1000
0.00019 0.13
CKMT2
0.06 0.03 0
-1000 0 1000
2.1e-06 0.18
SLC33A1
0.06 0.03 0
-1000 0 1000
0.00013 0.25
ARID5A
0.1 0.05 0
-1000 0 1000
3.6e-05 0.15
TEX9
0.06 0.03 0
-1000 0 1000
4.4e-05 0.14
RASSF9
0.06 0.03 0
-1000 0 1000
7e-07 0.21

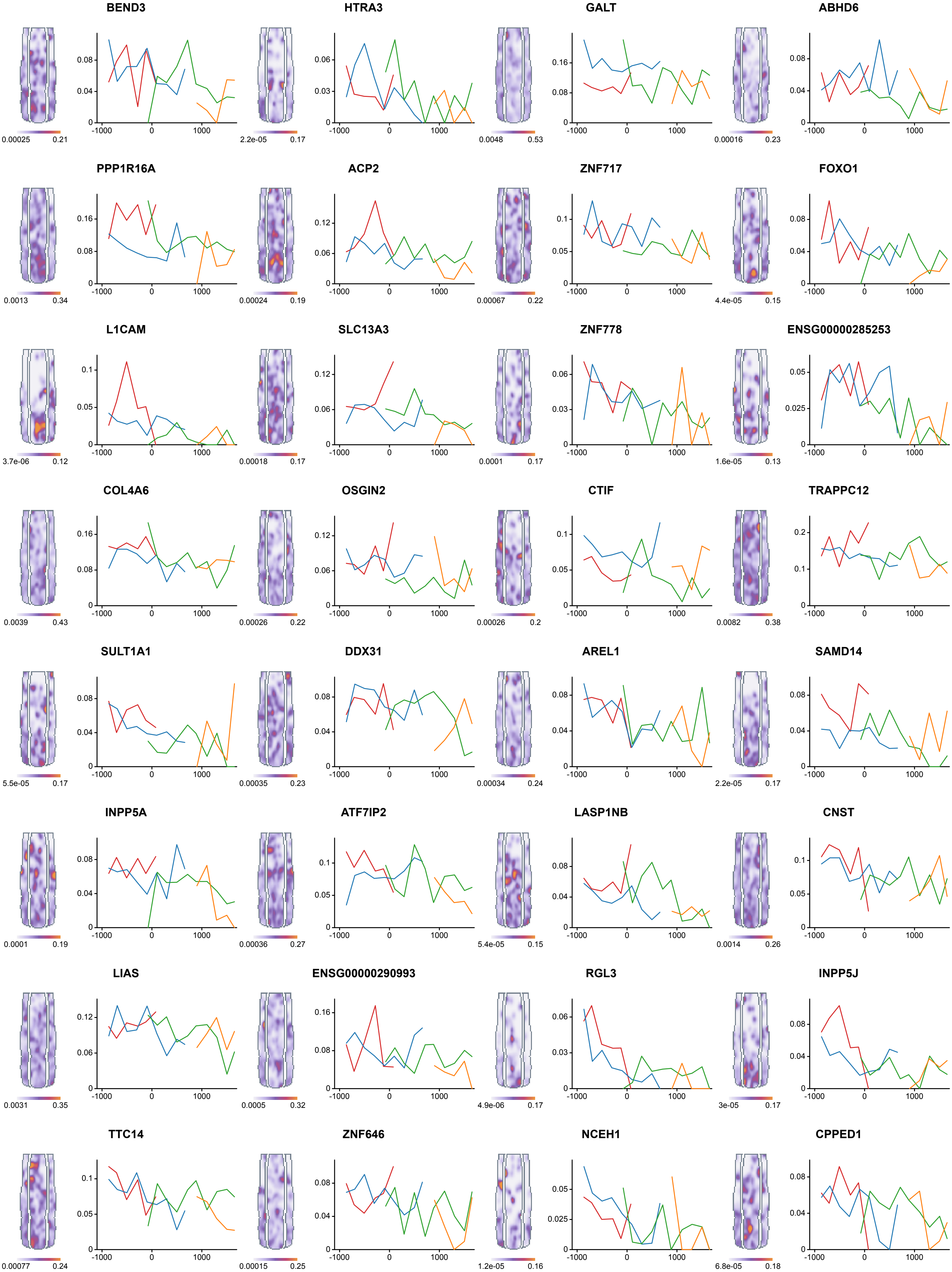

BEND3
0.08
0.04
0
-1000 0 1000
0.00025 0.21
HTRA3
0.06
0.03
0
-1000 0 1000
2.2e-05 0.17
GALT
0.16
0.08
0
-1000 0 1000
0.0048 0.53
ABHD6
0.08
0.04
0
-1000 0 1000
0.00016 0.23
PPP1R16A
0.16
0.08
0
-1000 0 1000
0.0013 0.34
ACP2
0.12
0.06
0
-1000 0 1000
0.00024 0.19
ZNF717
0.1
0.05
0
-1000 0 1000
0.00067 0.22
FOXO1
0.08
0.04
0
-1000 0 1000
4.4e-05 0.15
L1CAM
0.1
0.05
0
-1000 0 1000
3.7e-06 0.12
SLC13A3
0.12
0.06
0
-1000 0 1000
0.00018 0.17
ZNF778
0.06
0.03
0
-1000 0 1000
0.0001 0.17
ENSG00000285253
0.05
0.025
0
-1000 0 1000
1.6e-05 0.13
COL4A6
0.16
0.08
0
-1000 0 1000
0.0039 0.43
OSGIN2
0.12
0.06
0
-1000 0 1000
0.00026 0.22
CTIF
0.1
0.05
0
-1000 0 1000
0.00026 0.2
TRAPPC12
0.2
0.1
0
-1000 0 1000
0.0082 0.38
SULT1A1
0.08
0.04
0
-1000 0 1000
5.5e-05 0.17
DDX31
0.08
0.04
0
-1000 0 1000
0.00035 0.23
AREL1
0.08
0.04
0
-1000 0 1000
0.00034 0.24
SAMD14
0.08
0.04
0
-1000 0 1000
2.2e-05 0.17
INPP5A
0.08
0.04
0
-1000 0 1000
0.0001 0.19
ATF7IP2
0.1
0.05
0
-1000 0 1000
0.00036 0.27
LASP1NB
0.08
0.04
0
-1000 0 1000
5.4e-05 0.15
CNST
0.1
0.05
0
-1000 0 1000
0.0014 0.26
LIAS
0.12
0.06
0
-1000 0 1000
0.0031 0.35
ENSG00000290993
0.16
0.08
0
-1000 0 1000
0.0005 0.32
RGL3
0.06
0.03
0
-1000 0 1000
4.9e-06 0.17
INPP5J
0.08
0.04
0
-1000 0 1000
3e-05 0.17
TTC14
0.1
0.05
0
-1000 0 1000
0.00077 0.24
ZNF646
0.08
0.04
0
-1000 0 1000
0.00015 0.25
NCEH1
0.05
0.025
0
-1000 0 1000
1.2e-05 0.16
CPPED1
0.08
0.04
0
-1000 0 1000
6.8e-05 0.18

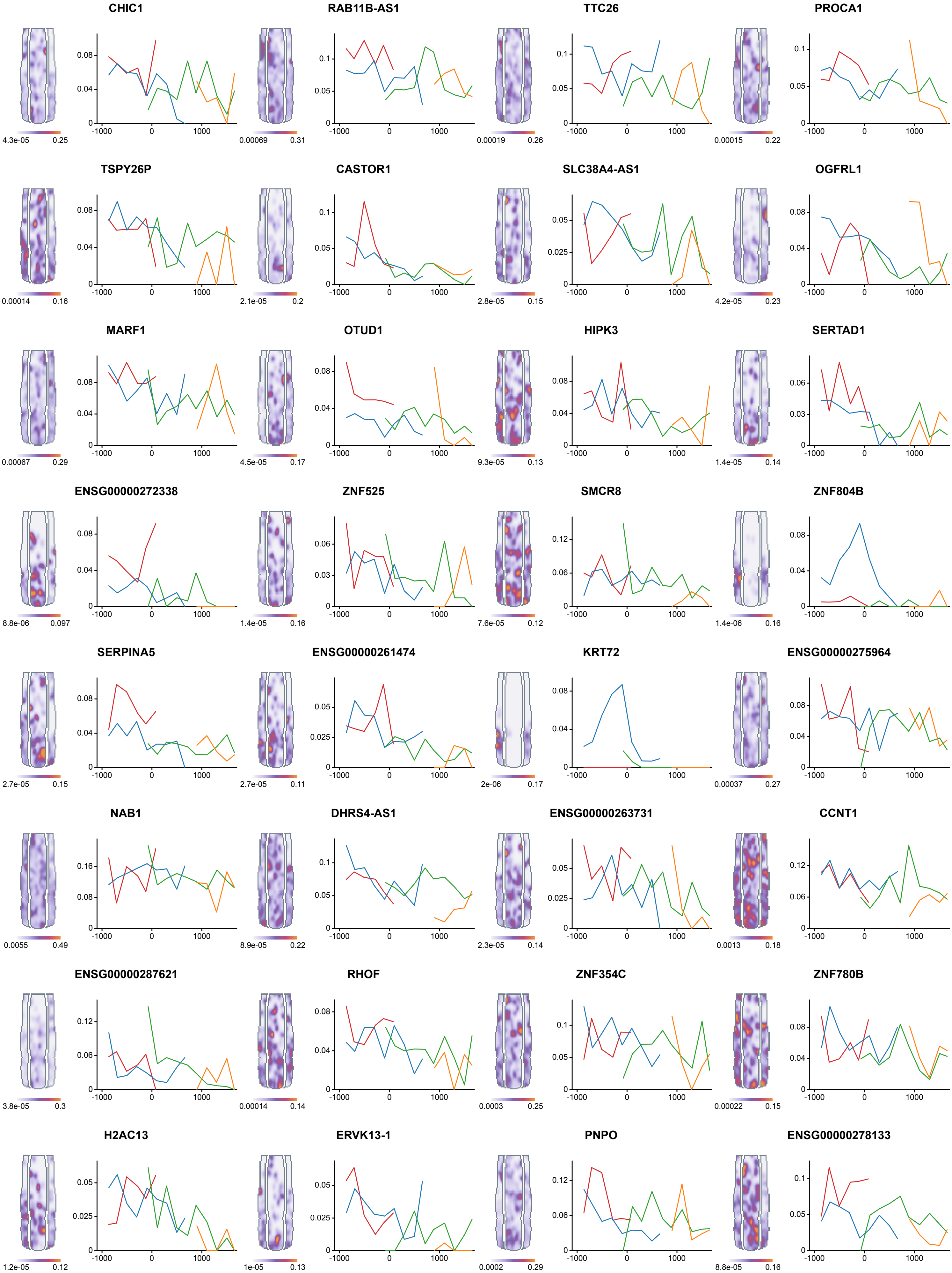

CHIC1
0.08
0.04
0
-1000 0 1000
4.3e-05 0.25

RAB11B-AS1
0.1
0.05
0
-1000 0 1000
0.00069 0.31

TTC26
0.1
0.05
0
-1000 0 1000
0.00019 0.26

PROCA1
0.1
0.05
0
-1000 0 1000
0.00015 0.22

TSPY26P
0.08
0.04
0
-1000 0 1000
0.00014 0.16

CASTOR1
0.1
0.05
0
-1000 0 1000
2.1e-05 0.2

SLC38A4-AS1
0.05
0.025
0
-1000 0 1000
2.8e-05 0.15

OGFRL1
0.08
0.04
0
-1000 0 1000
4.2e-05 0.23

MARF1
0.08
0.04
0
-1000 0 1000
0.00067 0.29

OTUD1
0.08
0.04
0
-1000 0 1000
4.5e-05 0.17

HIPK3
0.08
0.04
0
-1000 0 1000
9.3e-05 0.13

SERTAD1
0.06
0.03
0
-1000 0 1000
1.4e-05 0.14

ENSG00000272338
0.08
0.04
0
-1000 0 1000
8.8e-06 0.097

ZNF525
0.06
0.03
0
-1000 0 1000
1.4e-05 0.16

SMCR8
0.12
0.06
0
-1000 0 1000
7.6e-05 0.12

ZNF804B
0.08
0.04
0
-1000 0 1000
1.4e-06 0.16

SERPINA5
0.08
0.04
0
-1000 0 1000
2.7e-05 0.15

ENSG00000261474
0.05
0.025
0
-1000 0 1000
2.7e-05 0.11

KRT72
0.08
0.04
0
-1000 0 1000
2e-06 0.17

ENSG00000275964
0.08
0.04
0
-1000 0 1000
0.00037 0.27

NAB1
0.16
0.08
0
-1000 0 1000
0.0055 0.49

DHRS4-AS1
0.1
0.05
0
-1000 0 1000
8.9e-05 0.22

ENSG00000263731
0.05
0.025
0
-1000 0 1000
2.3e-05 0.14

CCNT1
0.12
0.06
0
-1000 0 1000
0.0013 0.18

ENSG00000287621
0.12
0.06
0
-1000 0 1000
3.8e-05 0.3

RHOF
0.08
0.04
0
-1000 0 1000
0.00014 0.14

ZNF354C
0.1
0.05
0
-1000 0 1000
0.0003 0.25

ZNF780B
0.08
0.04
0
-1000 0 1000
0.00022 0.15

H2AC13
0.05
0.025
0
-1000 0 1000
1.2e-05 0.12

ERVK13-1
0.05
0.025
0
-1000 0 1000
1e-05 0.13

PNPO
0.12
0.06
0
-1000 0 1000
0.0002 0.29

ENSG00000278133
0.1
0.05
0
-1000 0 1000
8.8e-05 0.16

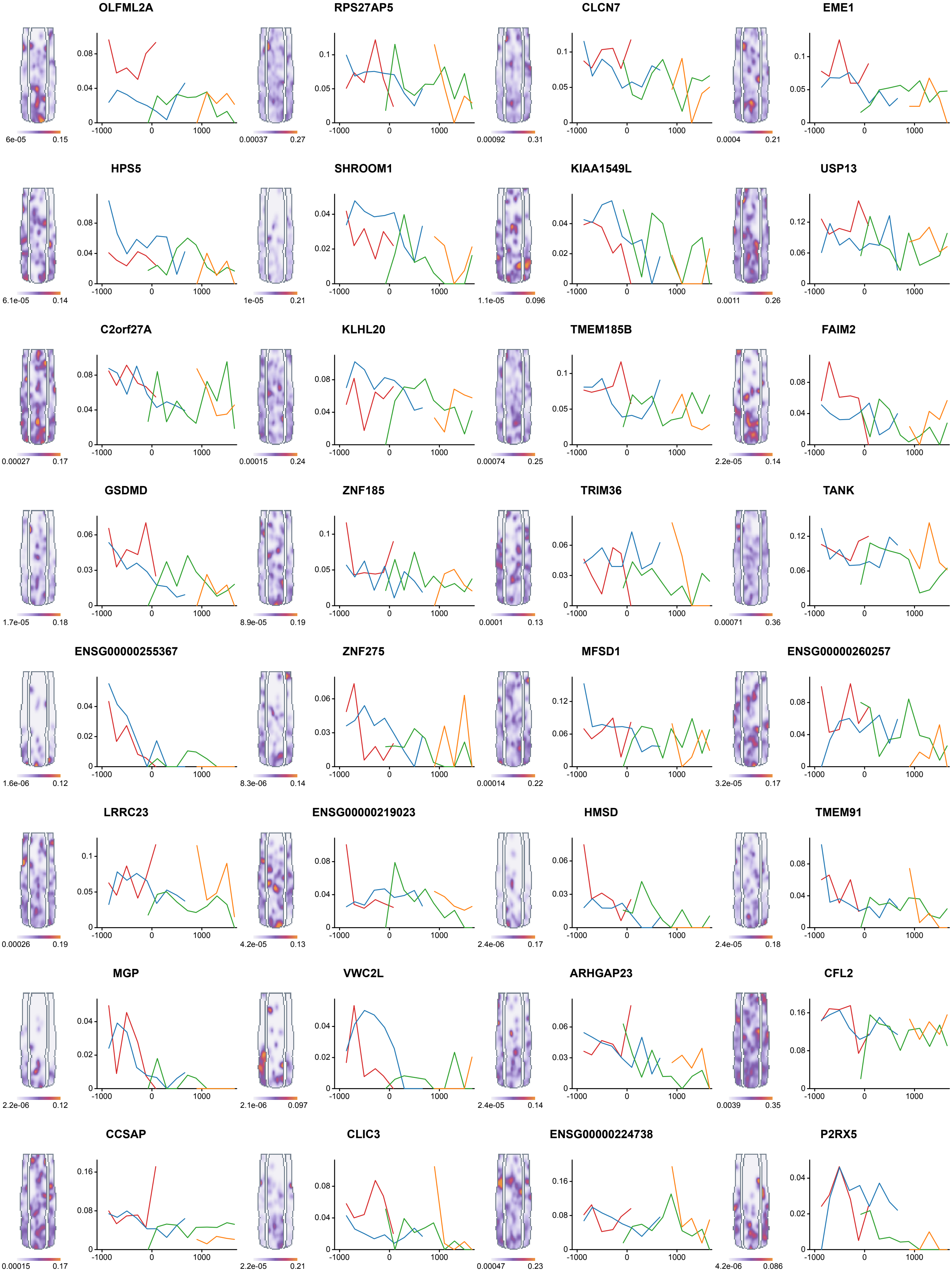

OLFML2A
0.08
0.04
0
-1000 0 1000
6e-05 0.15

RPS27AP5
0.1
0.05
0
-1000 0 1000
0.00037 0.27

CLCN7
0.1
0.05
0
-1000 0 1000
0.00092 0.31

EME1
0.1
0.05
0
-1000 0 1000
0.0004 0.21

HPS5
0.08
0.04
0
-1000 0 1000
6.1e-05 0.14

SHROOM1
0.04
0.02
0
-1000 0 1000
1e-05 0.21

KIAA1549L
0.04
0.02
0
-1000 0 1000
1.1e-05 0.096

USP13
0.12
0.06
0
-1000 0 1000
0.0011 0.26

C2orf27A
0.08
0.04
0
-1000 0 1000
0.00027 0.17

KLHL20
0.08
0.04
0
-1000 0 1000
0.00015 0.24

TMEM185B
0.1
0.05
0
-1000 0 1000
0.00074 0.25

FAIM2
0.08
0.04
0
-1000 0 1000
2.2e-05 0.14

GSDMD
0.06
0.03
0
-1000 0 1000
1.7e-05 0.18

ZNF185
0.1
0.05
0
-1000 0 1000
8.9e-05 0.19

TRIM36
0.06
0.03
0
-1000 0 1000
0.0001 0.13

TANK
0.12
0.06
0
-1000 0 1000
0.00071 0.36

ENSG00000255367
0.04
0.02
0
-1000 0 1000
1.6e-06 0.12

ZNF275
0.06
0.03
0
-1000 0 1000
8.3e-06 0.14

MFSD1
0.12
0.06
0
-1000 0 1000
0.00014 0.22

ENSG00000260257
0.08
0.04
0
-1000 0 1000
3.2e-05 0.17

LRRC23
0.1
0.05
0
-1000 0 1000
0.00026 0.19

ENSG00000219023
0.08
0.04
0
-1000 0 1000
4.2e-05 0.13

HMSD
0.06
0.03
0
-1000 0 1000
2.4e-06 0.17

TMEM91
0.08
0.04
0
-1000 0 1000
2.4e-05 0.18

MGP
0.04
0.02
0
-1000 0 1000
2.2e-06 0.12

VWC2L
0.04
0.02
0
-1000 0 1000
2.1e-06 0.097

ARHGAP23
0.06
0.03
0
-1000 0 1000
2.4e-05 0.14

CFL2
0.16
0.08
0
-1000 0 1000
0.0039 0.35

CCSAP
0.16
0.08
0
-1000 0 1000
0.00015 0.17

CLIC3
0.08
0.04
0
-1000 0 1000
2.2e-05 0.21

ENSG00000224738
0.16
0.08
0
-1000 0 1000
0.00047 0.23

P2RX5
0.04
0.02
0
-1000 0 1000
4.2e-06 0.086

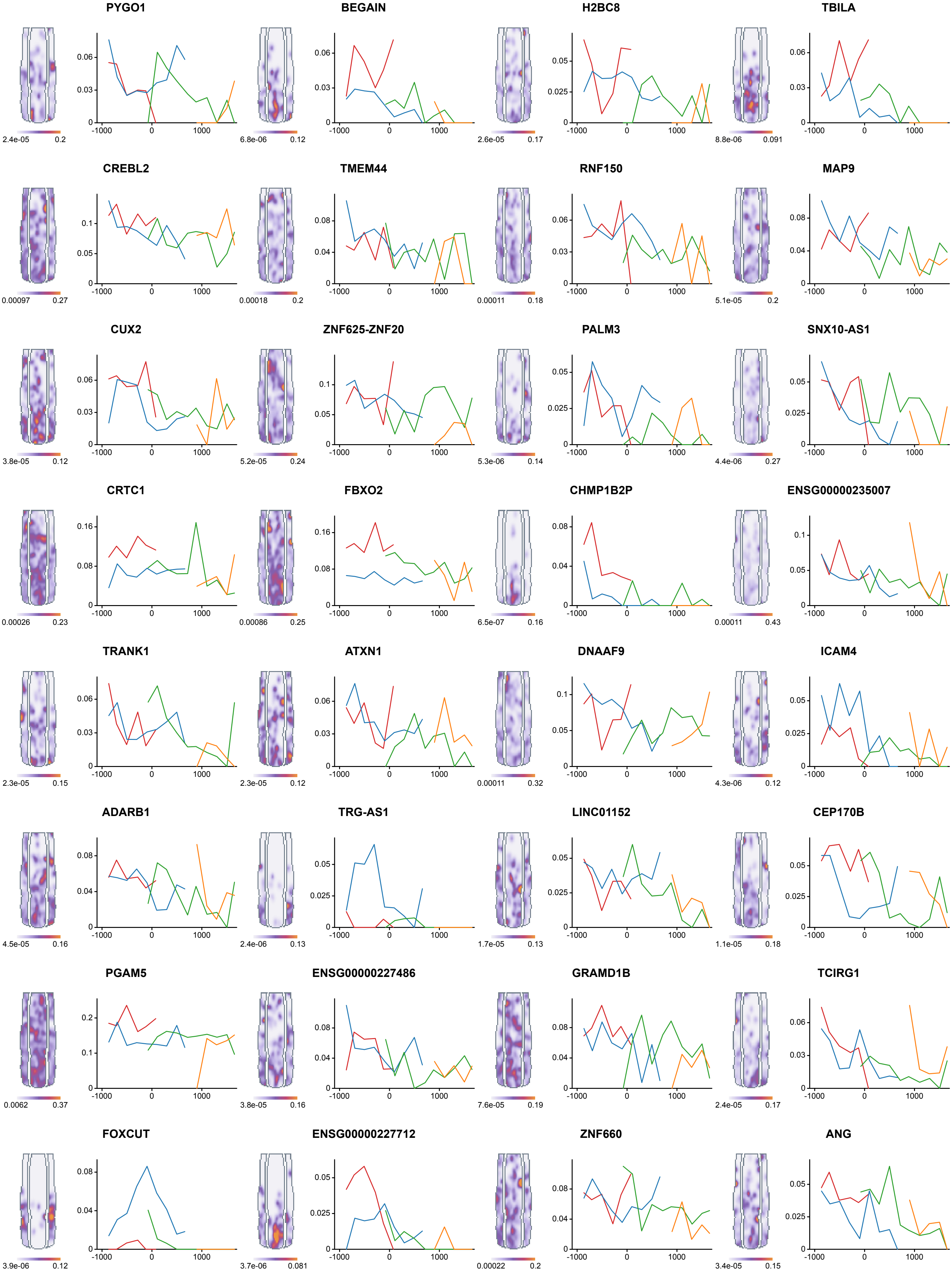

PYGO1
0.06 0.03 0
-1000 0 1000
2.4e-05 0.2
BEGAIN
0.06 0.03 0
-1000 0 1000
6.8e-06 0.12
H2BC8
0.05 0.025 0
-1000 0 1000
2.6e-05 0.17
TBILA
0.06 0.03 0
-1000 0 1000
8.8e-06 0.091
CREBL2
0.1 0.05 0
-1000 0 1000
0.00097 0.27
TMEM44
0.08 0.04 0
-1000 0 1000
0.00018 0.2
RNF150
0.06 0.03 0
-1000 0 1000
0.00011 0.18
MAP9
0.08 0.04 0
-1000 0 1000
5.1e-05 0.2
CUX2
0.06 0.03 0
-1000 0 1000
3.8e-05 0.12
ZNF625-ZNF20
0.1 0.05 0
-1000 0 1000
5.2e-05 0.24
PALM3
0.05 0.025 0
-1000 0 1000
5.3e-06 0.14
SNX10-AS1
0.05 0.025 0
-1000 0 1000
4.4e-06 0.27
CRTC1
0.16 0.08 0
-1000 0 1000
0.00026 0.23
FBXO2
0.16 0.08 0
-1000 0 1000
0.00086 0.25
CHMP1B2P
0.08 0.04 0
-1000 0 1000
6.5e-07 0.16
ENSG00000235007
0.1 0.05 0
-1000 0 1000
0.00011 0.43
TRANK1
0.06 0.03 0
-1000 0 1000
2.3e-05 0.15
ATXN1
0.06 0.03 0
-1000 0 1000
2.3e-05 0.12
DNAAF9
0.1 0.05 0
-1000 0 1000
0.00011 0.32
ICAM4
0.05 0
-1000 0 1000
4.3e-06 0.12
ADARB1
0.08 0.04 0
-1000 0 1000
4.5e-05 0.16
TRG-AS1
0.05 0.025 0
-1000 0 1000
2.4e-06 0.13
LINC01152
0.05 0.025 0
-1000 0 1000
1.7e-05 0.13
CEP170B
0.05 0.025 0
-1000 0 1000
1.1e-05 0.18
PGAM5
0.2 0.1 0
-1000 0 1000
0.0062 0.37
ENSG00000227486
0.08 0.04 0
-1000 0 1000
3.8e-05 0.16
GRAMD1B
0.08 0.04 0
-1000 0 1000
7.6e-05 0.19
TCIRG1
0.06 0.03 0
-1000 0 1000
2.4e-05 0.17
FOXCUT
0.08 0.04 0
-1000 0 1000
3.9e-06 0.12
ENSG00000227712
0.05 0.025 0
-1000 0 1000
3.7e-06 0.081
ZNF660
0.08 0.04 0
-1000 0 1000
0.00022 0.2
ANG
0.05 0.025 0
-1000 0 1000
3.4e-05 0.15

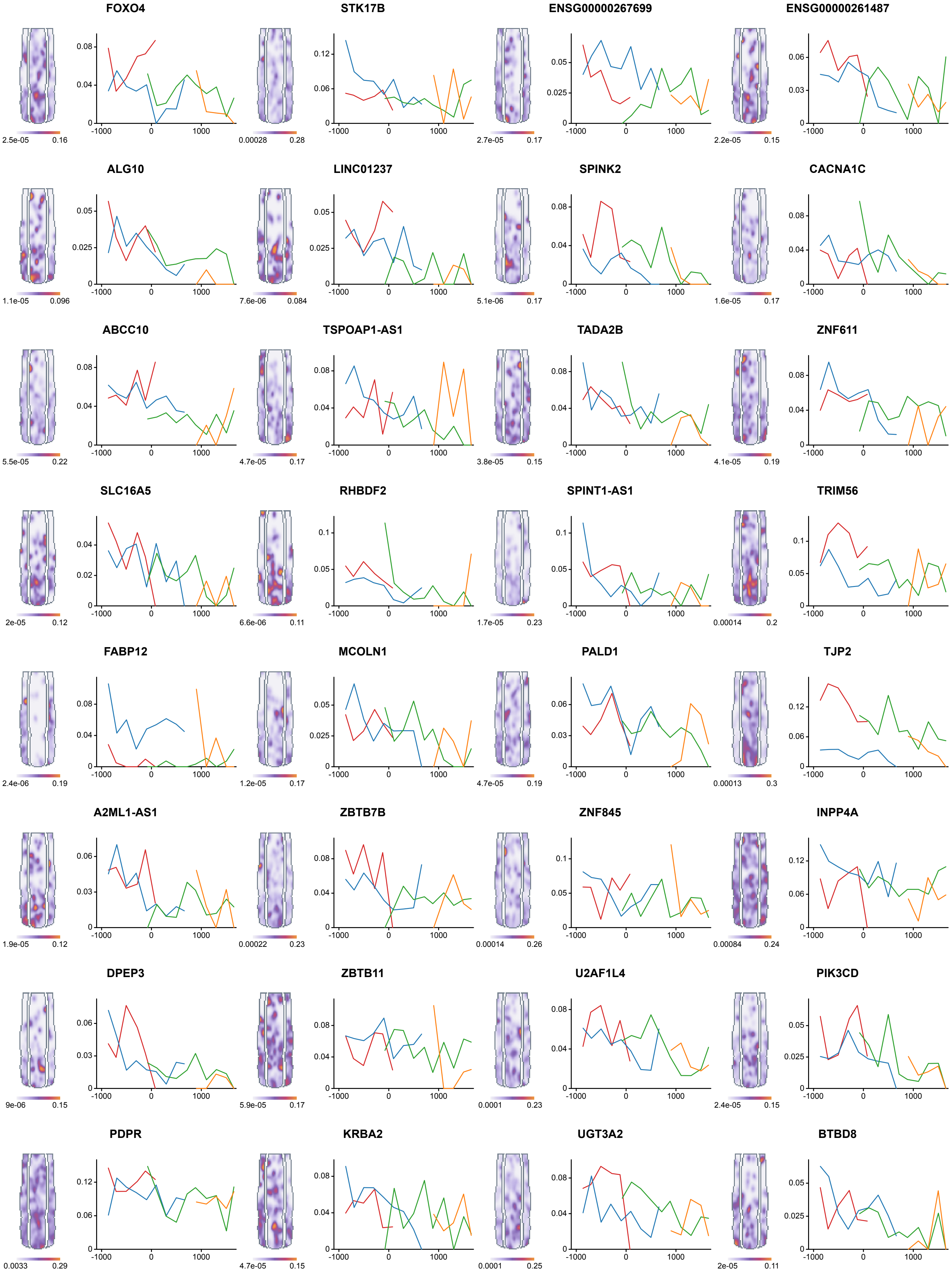

FOXO4
0.08 0.04 0
-1000 0 1000
2.5e-05 0.16

STK17B
0.12 0.06 0
-1000 0 1000
0.00028 0.28

ENSG00000267699
0.05 0.025 0
-1000 0 1000
2.7e-05 0.17

ENSG00000261487
0.06 0.03 0
-1000 0 1000
2.2e-05 0.15

ALG10
0.05 0.025 0
-1000 0 1000
1.1e-05 0.096

LINC01237
0.05 0.025 0
-1000 0 1000
7.6e-06 0.084

SPINK2
0.08 0.04 0
-1000 0 1000
5.1e-06 0.17

CACNA1C
0.08 0.04 0
-1000 0 1000
1.6e-05 0.17

ABCC10
0.08 0.04 0
-1000 0 1000
5.5e-05 0.22

TSPOAP1-AS1
0.08 0.04 0
-1000 0 1000
4.7e-05 0.17

TADA2B
0.08 0.04 0
-1000 0 1000
3.8e-05 0.15

ZNF611
0.08 0.04 0
-1000 0 1000
4.1e-05 0.19

SLC16A5
0.04 0.02 0
-1000 0 1000
2e-05 0.12

RHBDF2
0.1 0.05 0
-1000 0 1000
6.6e-06 0.11

SPINT1-AS1
0.1 0.05 0
-1000 0 1000
1.7e-05 0.23

TRIM56
0.1 0.05 0
-1000 0 1000
0.00014 0.2

FABP12
0.08 0.04 0
-1000 0 1000
2.4e-06 0.19

MCOLN1
0.05 0.025 0
-1000 0 1000
1.2e-05 0.17

PALD1
0.06 0.03 0
-1000 0 1000
4.7e-05 0.19

TJP2
0.12 0.06 0
-1000 0 1000
0.00013 0.3

A2ML1-AS1
0.06 0.03 0
-1000 0 1000
1.9e-05 0.12

ZBTB7B
0.08 0.04 0
-1000 0 1000
0.00022 0.23

ZNF845
0.1 0.05 0
-1000 0 1000
0.00014 0.26

INPP4A
0.12 0.06 0
-1000 0 1000
0.00084 0.24

DPEP3
0.06 0.03 0
-1000 0 1000
9e-06 0.15

ZBTB11
0.08 0.04 0
-1000 0 1000
5.9e-05 0.17

U2AF1L4
0.08 0.04 0
-1000 0 1000
0.0001 0.23

PIK3CD
0.05 0.025 0
-1000 0 1000
2.4e-05 0.15

PDPR
0.12 0.06 0
-1000 0 1000
0.0033 0.29

KRBA2
0.08 0.04 0
-1000 0 1000
4.7e-05 0.15

UGT3A2
0.08 0.04 0
-1000 0 1000
0.0001 0.25

BTBD8
0.05 0.025 0
-1000 0 1000
2e-05 0.11

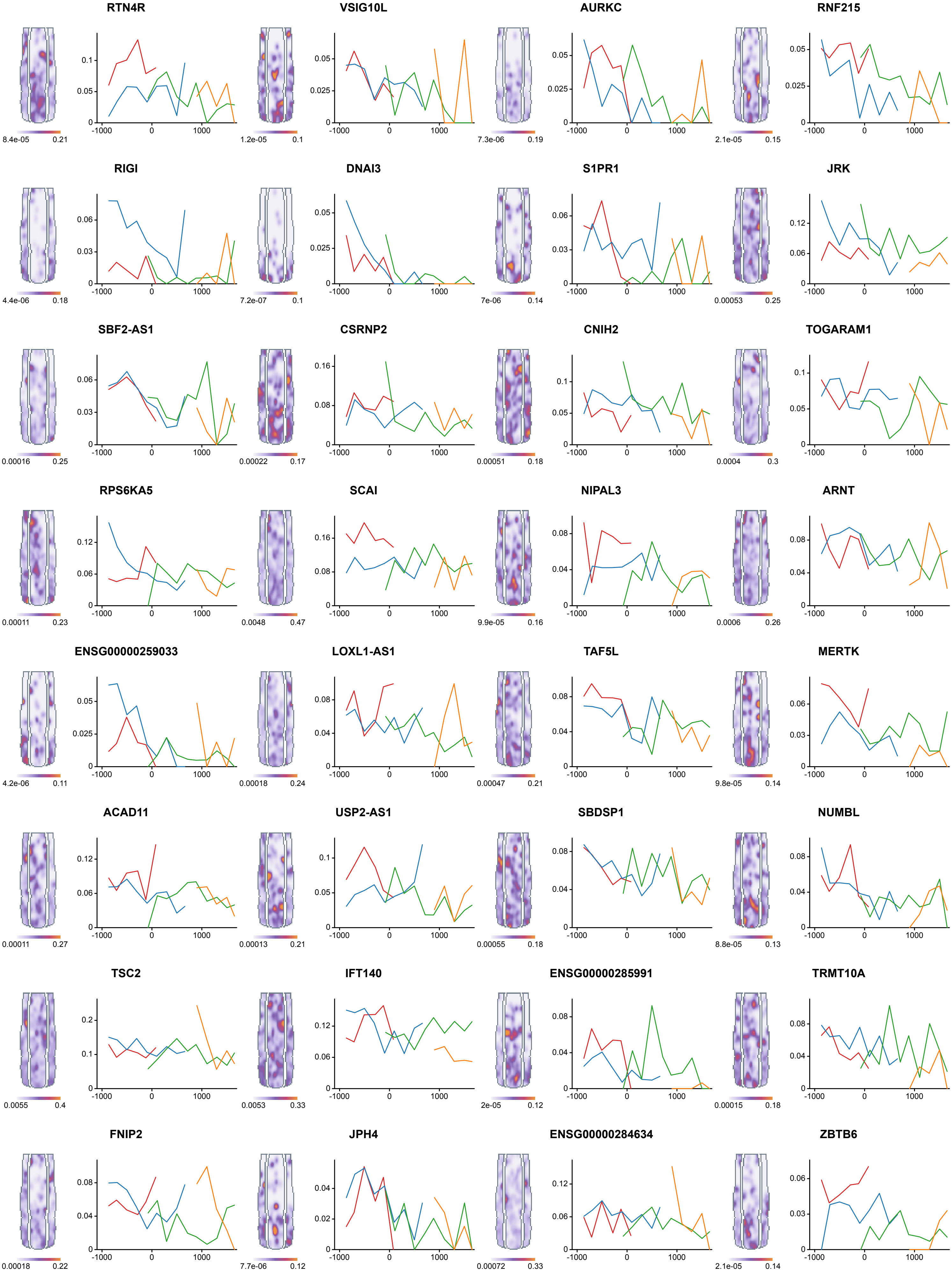

RTN4R
0.1 0.05 0
-1000 0 1000
8.4e-05 0.21
VSIG10L
0.05 0.025 0
-1000 0 1000
1.2e-05 0.1
AURKC
0.05 0.025 0
-1000 0 1000
7.3e-06 0.19
RNF215
0.05 0.025 0
-1000 0 1000
2.1e-05 0.15
RIGI
0.06 0.03 0
-1000 0 1000
4.4e-06 0.18
DNAI3
0.05 0.025 0
-1000 0 1000
7.2e-07 0.1
S1PR1
0.06 0.03 0
-1000 0 1000
7e-06 0.14
JRK
0.12 0.06 0
-1000 0 1000
0.00053 0.25
SBF2-AS1
0.06 0.03 0
-1000 0 1000
0.00016 0.25
CSRNP2
0.16 0.08 0
-1000 0 1000
0.00022 0.17
CNIH2
0.1 0.05 0
-1000 0 1000
0.00051 0.18
TOGARAM1
0.1 0.05 0
-1000 0 1000
0.0004 0.3
RPS6KA5
0.12 0.06 0
-1000 0 1000
0.00011 0.23
SCAI
0.16 0.08 0
-1000 0 1000
0.0048 0.47
NIPAL3
0.08 0.04 0
-1000 0 1000
9.9e-05 0.16
ARNT
0.08 0.04 0
-1000 0 1000
0.0006 0.26
ENSG00000259033
0.05 0.025 0
-1000 0 1000
4.2e-06 0.11
LOXL1-AS1
0.08 0.04 0
-1000 0 1000
0.00018 0.24
TAF5L
0.08 0.04 0
-1000 0 1000
0.00047 0.21
MERTK
0.06 0.03 0
-1000 0 1000
9.8e-05 0.14
ACAD11
0.12 0.06 0
-1000 0 1000
0.00011 0.27
USP2-AS1
0.1 0.05 0
-1000 0 1000
0.00013 0.21
SBDSP1
0.08 0.04 0
-1000 0 1000
0.00055 0.18
NUMBL
0.08 0.04 0
-1000 0 1000
8.8e-05 0.13
TSC2
0.2 0.1 0
-1000 0 1000
0.0055 0.4
IFT140
0.12 0.06 0
-1000 0 1000
0.0053 0.33
ENSG00000285991
0.08 0.04 0
-1000 0 1000
2e-05 0.12
TRMT10A
0.08 0.04 0
-1000 0 1000
0.00015 0.18
FNIP2
0.08 0.04 0
-1000 0 1000
0.00018 0.22
JPH4
0.04 0.02 0
-1000 0 1000
7.7e-06 0.12
ENSG00000284634
0.12 0.06 0
-1000 0 1000
0.00072 0.33
ZBTB6
0.06 0.03 0
-1000 0 1000
2.1e-05 0.14

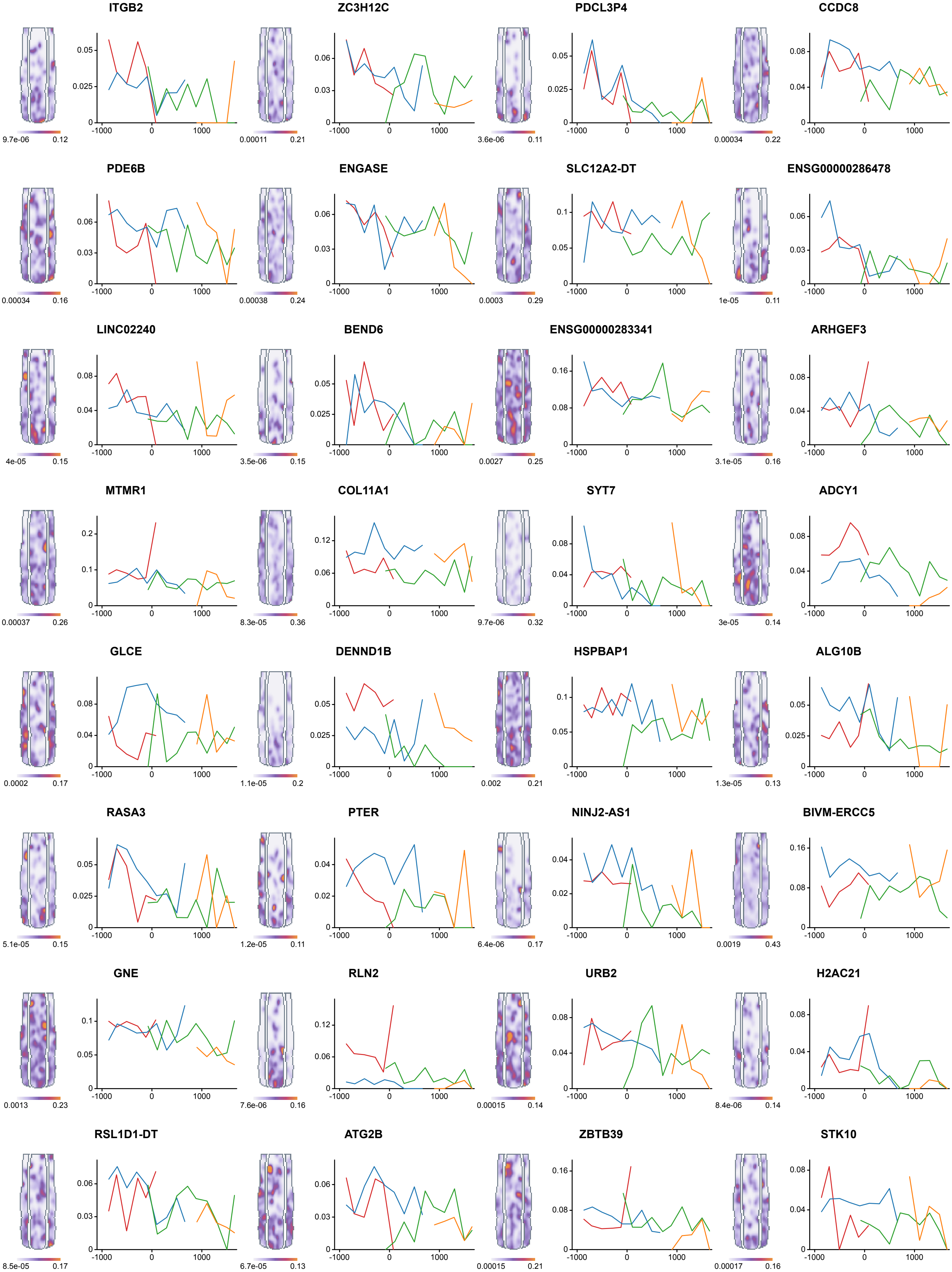

ITGB2
0.05 0.025 0
-1000 0 1000
9.7e-06 0.12
ZC3H12C
0.06 0.03 0
-1000 0 1000
0.00011 0.21
PDCL3P4
0.05 0.025 0
-1000 0 1000
3.6e-06 0.11
CCDC8
0.08 0.04 0
-1000 0 1000
0.00034 0.22
PDE6B
0.06 0.03 0
-1000 0 1000
0.00034 0.16
ENGASE
0.06 0.03 0
-1000 0 1000
0.00038 0.24
SLC12A2-DT
0.1 0.05 0
-1000 0 1000
0.0003 0.29
ENSG00000286478
0.06 0.03 0
-1000 0 1000
1e-05 0.11
LINC02240
0.08 0.04 0
-1000 0 1000
4e-05 0.15
BEND6
0.05 0.025 0
-1000 0 1000
3.5e-06 0.15
ENSG00000283341
0.16 0.08 0
-1000 0 1000
0.0027 0.25
ARHGEF3
0.08 0.04 0
-1000 0 1000
3.1e-05 0.16
MTMR1
0.2 0.1 0
-1000 0 1000
0.00037 0.26
COL11A1
0.12 0.06 0
-1000 0 1000
8.3e-05 0.36
SYT7
0.08 0.04 0
-1000 0 1000
9.7e-06 0.32
ADCY1
0.08 0.04 0
-1000 0 1000
3e-05 0.14
GLCE
0.08 0.04 0
-1000 0 1000
0.0002 0.17
DENND1B
0.05 0.025 0
-1000 0 1000
1.1e-05 0.2
HSPBAP1
0.1 0.05 0
-1000 0 1000
0.002 0.21
ALG10B
0.05 0.025 0
-1000 0 1000
1.3e-05 0.13
RASA3
0.05 0.025 0
-1000 0 1000
5.1e-05 0.15
PTER
0.04 0.02 0
-1000 0 1000
1.2e-05 0.11
NINJ2-AS1
0.04 0.02 0
-1000 0 1000
6.4e-06 0.17
BIVM-ERCC5
0.16 0.08 0
-1000 0 1000
0.0019 0.43
GNE
0.1 0.05 0
-1000 0 1000
0.0013 0.23
RLN2
0.12 0.06 0
-1000 0 1000
7.6e-06 0.16
URB2
0.08 0.04 0
-1000 0 1000
0.00015 0.14
H2AC21
0.08 0.04 0
-1000 0 1000
8.4e-06 0.14
RSL1D1-DT
0.06 0.03 0
-1000 0 1000
8.5e-05 0.17
ATG2B
0.06 0.03 0
-1000 0 1000
6.7e-05 0.13
ZBTB39
0.16 0.08 0
-1000 0 1000
0.00015 0.21
STK10
0.08 0.04 0
-1000 0 1000
0.00017 0.16

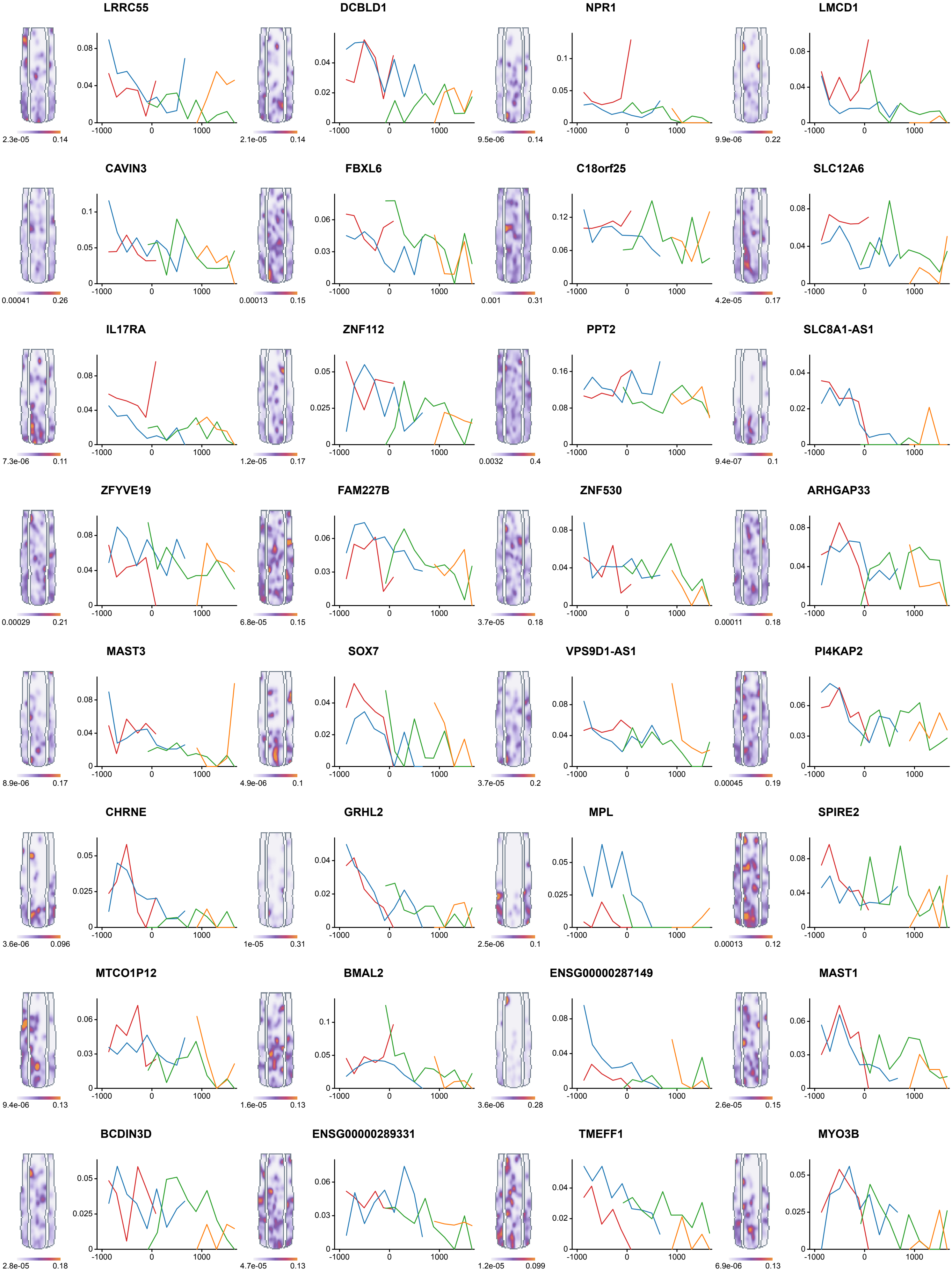

LRRC55
0.08
0.04
0
-1000 0 1000
2.3e-05 0.14

DCBLD1
0.04
0.02
0
-1000 0 1000
2.1e-05 0.14

NPR1
0.1
0.05
0
-1000 0 1000
9.5e-06 0.14

LMCD1
0.08
0.04
0
-1000 0 1000
9.9e-06 0.22

CAVIN3
0.1
0.05
0
-1000 0 1000
0.00041 0.26

FBXL6
0.06
0.03
0
-1000 0 1000
0.00013 0.15

C18orf25
0.12
0.06
0
-1000 0 1000
0.001 0.31

SLC12A6
0.08
0.04
0
-1000 0 1000
4.2e-05 0.17

IL17RA
0.08
0.04
0
-1000 0 1000
7.3e-06 0.11

ZNF112
0.05
0.025
0
-1000 0 1000
1.2e-05 0.17

PPT2
0.16
0.08
0
-1000 0 1000
0.0032 0.4

SLC8A1-AS1
0.04
0.02
0
-1000 0 1000
9.4e-07 0.1

ZFYVE19
0.08
0.04
0
-1000 0 1000
0.00029 0.21

FAM227B
0.06
0.03
0
-1000 0 1000
6.8e-05 0.15

ZNF530
0.08
0.04
0
-1000 0 1000
3.7e-05 0.18

ARHGAP33
0.08
0.04
0
-1000 0 1000
0.00011 0.18

MAST3
0.08
0.04
0
-1000 0 1000
8.9e-06 0.17

SOX7
0.04
0.02
0
-1000 0 1000
4.9e-06 0.1

VPS9D1-AS1
0.08
0.04
0
-1000 0 1000
3.7e-05 0.2

PI4KAP2
0.06
0.03
0
-1000 0 1000
0.00045 0.19

CHRNE
0.05
0.025
0
-1000 0 1000
3.6e-06 0.096

GRHL2
0.04
0.02
0
-1000 0 1000
1e-05 0.31

MPL
0.05
0.025
0
-1000 0 1000
2.5e-06 0.1

SPIRE2
0.08
0.04
0
-1000 0 1000
0.00013 0.12

MTCO1P12
0.06
0.03
0
-1000 0 1000
9.4e-06 0.13

BMAL2
0.1
0.05
0
-1000 0 1000
1.6e-05 0.13

ENSG00000287149
0.08
0.04
0
-1000 0 1000
3.6e-06 0.28

MAST1
0.06
0.03
0
-1000 0 1000
2.6e-05 0.15

BCDIN3D
0.05
0.025
0
-1000 0 1000
2.8e-05 0.18

ENSG00000289331
0.06
0.03
0
-1000 0 1000
4.7e-05 0.13

TMEFF1
0.04
0.02
0
-1000 0 1000
1.2e-05 0.099

MYO3B
0.05
0.025
0
-1000 0 1000
6.9e-06 0.13

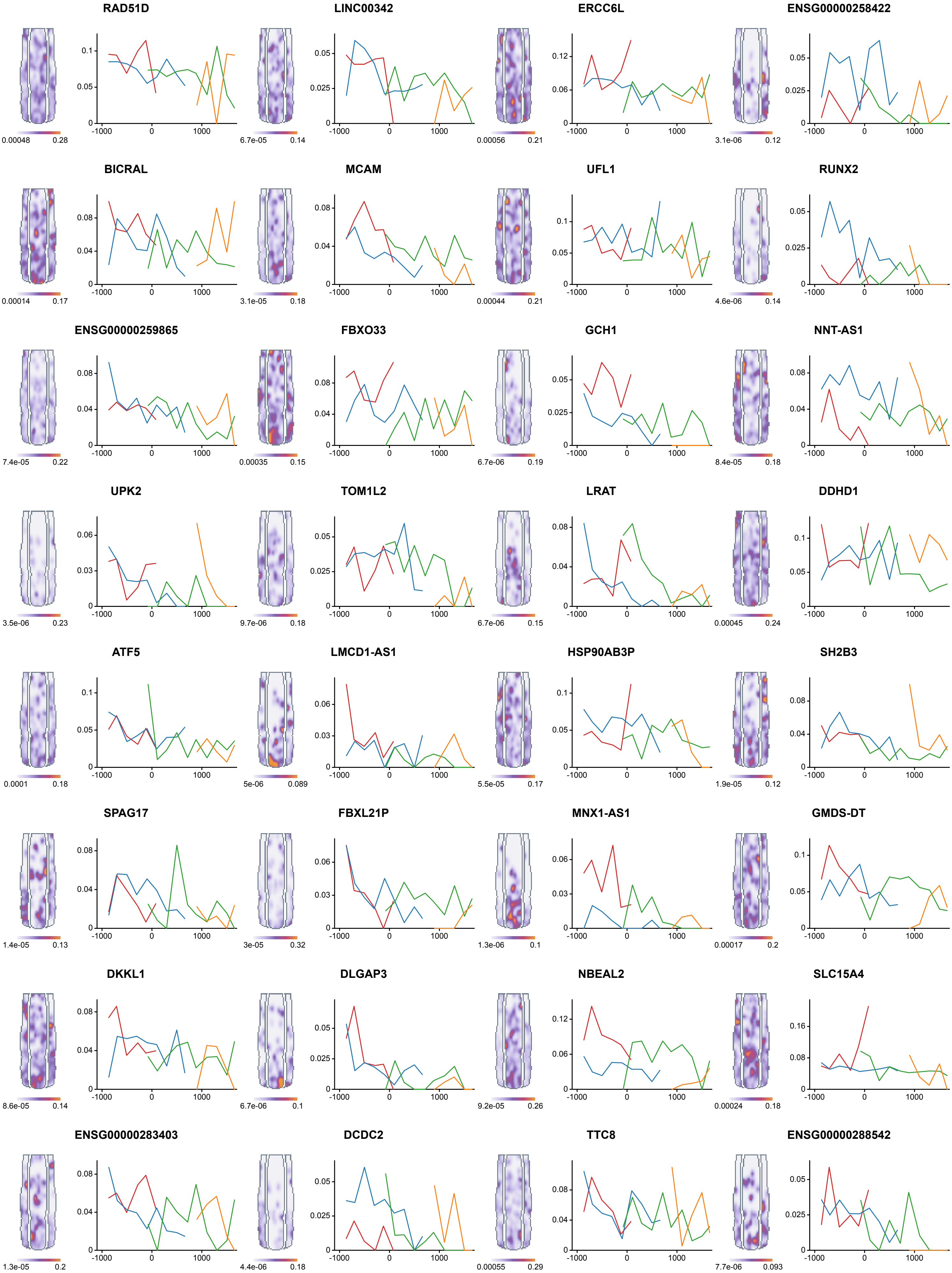

RAD51D
0.1
0.05
0
-1000 0 1000
0.00048 0.28

LINC00342
0.05
0.025
0
-1000 0 1000
6.7e-05 0.14

ERCC6L
0.12
0.06
0
-1000 0 1000
0.00056 0.21

ENSG00000258422
0.05
0.025
0
-1000 0 1000
3.1e-06 0.12

BICRAL
0.08
0.04
0
-1000 0 1000
0.00014 0.17

MCAM
0.08
0.04
0
-1000 0 1000
3.1e-05 0.18

UFL1
0.1
0.05
0
-1000 0 1000
0.00044 0.21

RUNX2
0.05
0.025
0
-1000 0 1000
4.6e-06 0.14

ENSG00000259865
0.08
0.04
0
-1000 0 1000
7.4e-05 0.22

FBXO33
0.08
0.04
0
-1000 0 1000
0.00035 0.15

GCH1
0.05
0.025
0
-1000 0 1000
6.7e-06 0.19

NNT-AS1
0.08
0.04
0
-1000 0 1000
8.4e-05 0.18

UPK2
0.06
0.03
0
-1000 0 1000
3.5e-06 0.23

TOM1L2
0.05
0.025
0
-1000 0 1000
9.7e-06 0.18

LRAT
0.08
0.04
0
-1000 0 1000
6.7e-06 0.15

DDHD1
0.1
0.05
0
-1000 0 1000
0.00045 0.24

ATF5
0.1
0.05
0
-1000 0 1000
0.0001 0.18

LMCD1-AS1
0.06
0.03
0
-1000 0 1000
5e-06 0.089

HSP90AB3P
0.1
0.05
0
-1000 0 1000
5.5e-05 0.17

SH2B3
0.08
0.04
0
-1000 0 1000
1.9e-05 0.12

SPAG17
0.08
0.04
0
-1000 0 1000
1.4e-05 0.13

FBXL21P
0.06
0.03
0
-1000 0 1000
3e-05 0.32

MNX1-AS1
0.06
0.03
0
-1000 0 1000
1.3e-06 0.1

GMDS-DT
0.1
0.05
0
-1000 0 1000
0.00017 0.2

DKKL1
0.08
0.04
0
-1000 0 1000
8.6e-05 0.14

DLGAP3
0.05
0.025
0
-1000 0 1000
6.7e-06 0.1

NBEAL2
0.12
0.06
0
-1000 0 1000
9.2e-05 0.26

SLC15A4
0.16
0.08
0
-1000 0 1000
0.00024 0.18

ENSG00000283403
0.08
0.04
0
-1000 0 1000
1.3e-05 0.2

DCDC2
0.05
0.025
0
-1000 0 1000
4.4e-06 0.18

TTC8
0.08
0.04
0
-1000 0 1000
0.00055 0.29

ENSG00000288542
0.05
0.025
0
-1000 0 1000
7.7e-06 0.093

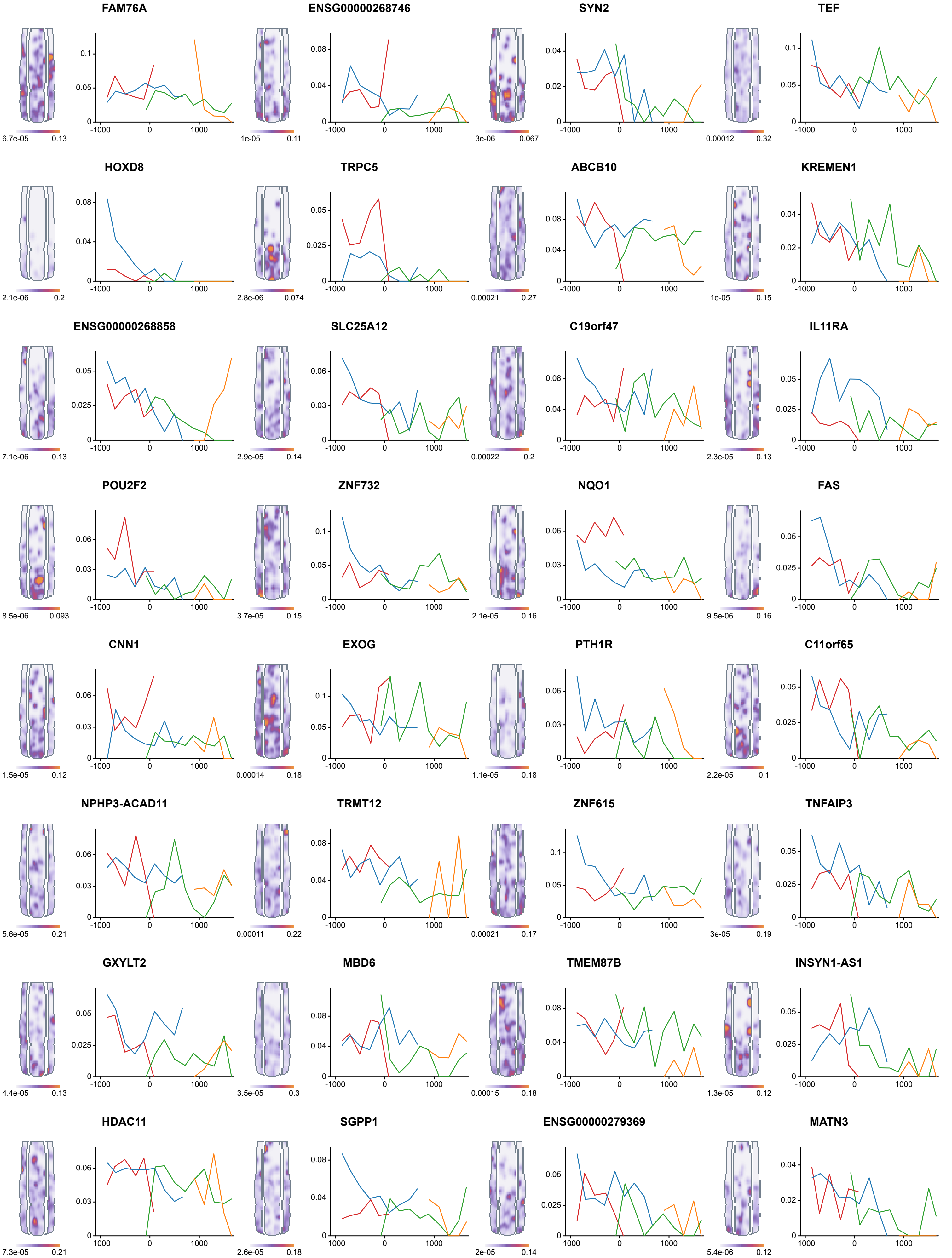

FAM76A
0.1
0.05
0
-1000 0 1000
6.7e-05 0.13

ENSG00000268746
0.08
0.04
0
-1000 0 1000
1e-05 0.11

SYN2
0.04
0.02
0
-1000 0 1000
3e-06 0.067

TEF
0.1
0.05
0
-1000 0 1000
0.00012 0.32

HOXD8
0.08
0.04
0
-1000 0 1000
2.1e-06 0.2

TRPC5
0.05
0.025
0
-1000 0 1000
2.8e-06 0.074

ABCB10
0.08
0.04
0
-1000 0 1000
0.00021 0.27

KREMEN1
0.04
0.02
0
-1000 0 1000
1e-05 0.15

ENSG00000268858
0.05
0.025
0
-1000 0 1000
7.1e-06 0.13

SLC25A12
0.06
0.03
0
-1000 0 1000
2.9e-05 0.14

C19orf47
0.08
0.04
0
-1000 0 1000
0.00022 0.2

IL11RA
0.05
0.025
0
-1000 0 1000
2.3e-05 0.13

POU2F2
0.06
0.03
0
-1000 0 1000
8.5e-06 0.093

ZNF732
0.1
0.05
0
-1000 0 1000
3.7e-05 0.15

NQO1
0.06
0.03
0
-1000 0 1000
2.1e-05 0.16

FAS
0.05
0.025
0
-1000 0 1000
9.5e-06 0.16

CNN1
0.06
0.03
0
-1000 0 1000
1.5e-05 0.12

EXOG
0.1
0.05
0
-1000 0 1000
0.00014 0.18

PTH1R
0.06
0.03
0
-1000 0 1000
1.1e-05 0.18

C11orf65
0.05
0.025
0
-1000 0 1000
2.2e-05 0.1

NPHP3-ACAD11
0.06
0.03
0
-1000 0 1000
5.6e-05 0.21

TRMT12
0.08
0.04
0
-1000 0 1000
0.00011 0.22

ZNF615
0.1
0.05
0
-1000 0 1000
0.00021 0.17

TNFAIP3
0.05
0.025
0
-1000 0 1000
3e-05 0.19

GXYLT2
0.05
0.025
0
-1000 0 1000
4.4e-05 0.13

MBD6
0.08
0.04
0
-1000 0 1000
3.5e-05 0.3

TMEM87B
0.08
0.04
0
-1000 0 1000
0.00015 0.18

INSYN1-AS1
0.05
0.025
0
-1000 0 1000
1.3e-05 0.12

HDAC11
0.06
0.03
0
-1000 0 1000
7.3e-05 0.21

SGPP1
0.08
0.04
0
-1000 0 1000
2.6e-05 0.18

ENSG00000279369
0.05
0.025
0
-1000 0 1000
2e-05 0.14

MATN3
0.04
0.02
0
-1000 0 1000
5.4e-06 0.12

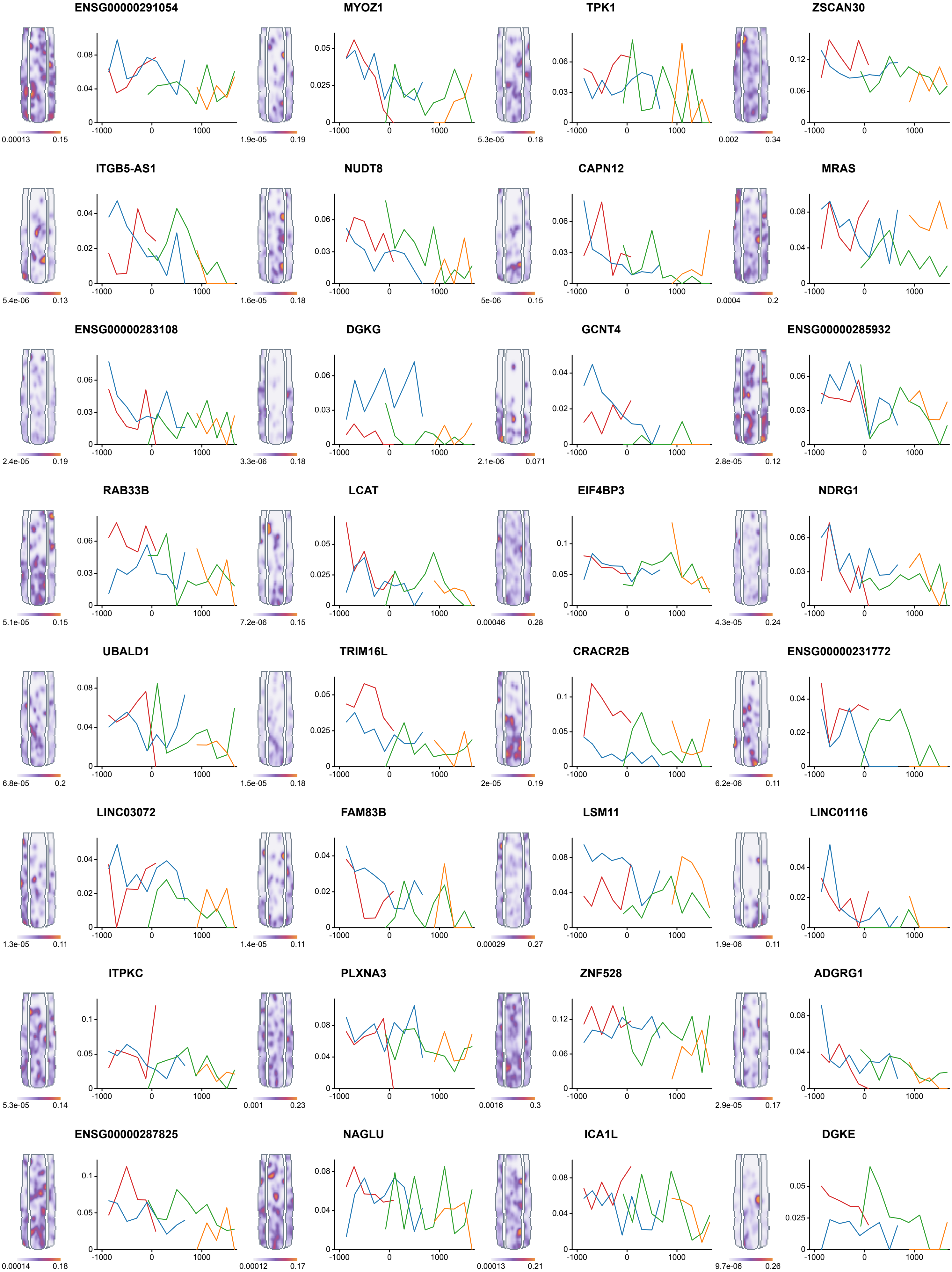

ENSG00000291054
0.08 0.04 0
-1000 0 1000
0.00013 0.15
MYOZ1
0.05 0.025 0
-1000 0 1000
1.9e-05 0.19
TPK1
0.06 0.03 0
-1000 0 1000
5.3e-05 0.18
ZSCAN30
0.12 0.06 0
-1000 0 1000
0.002 0.34
ITGB5-AS1
0.04 0.02 0
-1000 0 1000
5.4e-06 0.13
NUDT8
0.06 0.03 0
-1000 0 1000
1.6e-05 0.18
CAPN12
0.06 0.03 0
-1000 0 1000
5e-06 0.15
MRAS
0.08 0.04 0
-1000 0 1000
0.0004 0.2
ENSG00000283108
0.06 0.03 0
-1000 0 1000
2.4e-05 0.19
DGKG
0.06 0.03 0
-1000 0 1000
3.3e-06 0.18
GCNT4
0.04 0.02 0
-1000 0 1000
2.1e-06 0.071
ENSG00000285932
0.06 0.03 0
-1000 0 1000
2.8e-05 0.12
RAB33B
0.06 0.03 0
-1000 0 1000
5.1e-05 0.15
LCAT
0.05 0.025 0
-1000 0 1000
7.2e-06 0.15
EIF4BP3
0.1 0.05 0
-1000 0 1000
0.00046 0.28
NDRG1
0.06 0.03 0
-1000 0 1000
4.3e-05 0.24
UBALD1
0.08 0.04 0
-1000 0 1000
6.8e-05 0.2
TRIM16L
0.05 0.025 0
-1000 0 1000
1.5e-05 0.18
CRACR2B
0.1 0.05 0
-1000 0 1000
2e-05 0.19
ENSG00000231772
0.04 0.02 0
-1000 0 1000
6.2e-06 0.11
LINC03072
0.04 0.02 0
-1000 0 1000
1.3e-05 0.11
FAM83B
0.04 0.02 0
-1000 0 1000
1.4e-05 0.11
LSM11
0.08 0.04 0
-1000 0 1000
0.00029 0.27
LINC01116
0.04 0.02 0
-1000 0 1000
1.9e-06 0.11
ITPKC
0.1 0.05 0
-1000 0 1000
5.3e-05 0.14
PLXNA3
0.08 0.04 0
-1000 0 1000
0.001 0.23
ZNF528
0.12 0.06 0
-1000 0 1000
0.0016 0.3
ADGRG1
0.08 0.04 0
-1000 0 1000
2.9e-05 0.17
ENSG00000287825
0.1 0.05 0
-1000 0 1000
0.00014 0.18
NAGLU
0.08 0.04 0
-1000 0 1000
0.00012 0.17
ICA1L
0.08 0.04 0
-1000 0 1000
0.00013 0.21
DGKE
0.05 0.025 0
-1000 0 1000
9.7e-06 0.26

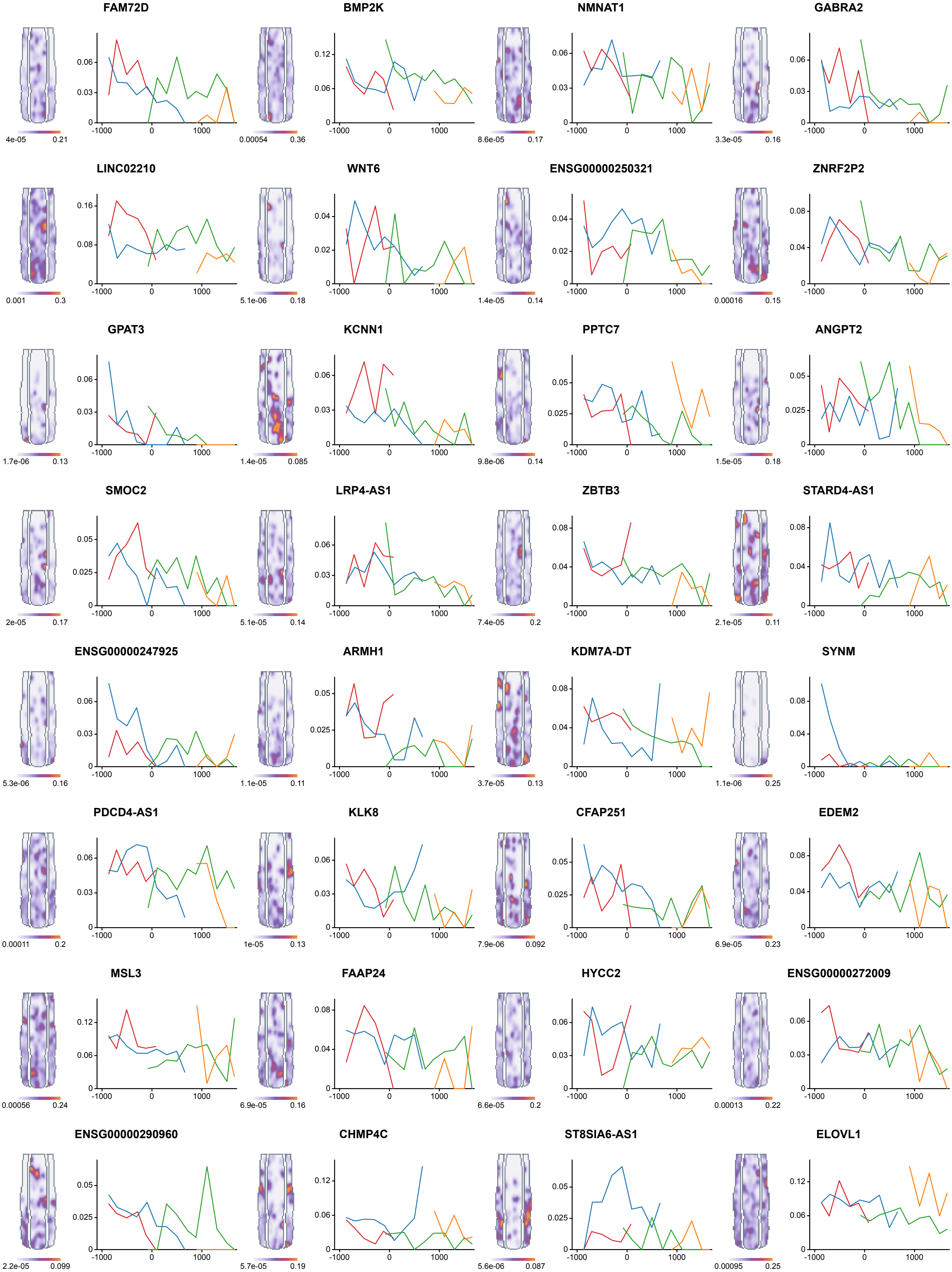

FAM72D
0.06
0.03
0
-1000 0 1000
4e-05 0.21

BMP2K
0.12
0.06
0
-1000 0 1000
0.00054 0.36

NMNAT1
0.06
0.03
0
-1000 0 1000
8.6e-05 0.17

GABRA2
0.06
0.03
0
-1000 0 1000
3.3e-05 0.16

LINC02210
0.16
0.08
0
-1000 0 1000
0.001 0.3

WNT6
0.04
0.02
0
-1000 0 1000
5.1e-06 0.18

ENSG00000250321
0.04
0.02
0
-1000 0 1000
1.4e-05 0.14

ZNRF2P2
0.08
0.04
0
-1000 0 1000
0.00016 0.15

GPAT3
0.06
0.03
0
-1000 0 1000
1.7e-06 0.13

KCNN1
0.06
0.03
0
-1000 0 1000
1.4e-05 0.085

PPTC7
0.05
0.025
0
-1000 0 1000
9.8e-06 0.14

ANGPT2
0.05
0.025
0
-1000 0 1000
1.5e-05 0.18

SMOC2
0.05
0.025
0
-1000 0 1000
2e-05 0.17

LRP4-AS1
0.06
0.03
0
-1000 0 1000
5.1e-05 0.14

ZBTB3
0.08
0.04
0
-1000 0 1000
7.4e-05 0.2

STARD4-AS1
0.08
0.04
0
-1000 0 1000
2.1e-05 0.11

ENSG00000247925
0.06
0.03
0
-1000 0 1000
5.3e-06 0.16

ARMH1
0.05
0.025
0
-1000 0 1000
1.1e-05 0.11

KDM7A-DT
0.08
0.04
0
-1000 0 1000
3.7e-05 0.13

SYNM
0.08
0.04
0
-1000 0 1000
1.1e-06 0.25

PDCD4-AS1
0.06
0.03
0
-1000 0 1000
0.00011 0.2

KLK8
0.06
0.03
0
-1000 0 1000
1e-05 0.13

CFAP251
0.05
0.025
0
-1000 0 1000
7.9e-06 0.092

EDEM2
0.08
0.04
0
-1000 0 1000
6.9e-05 0.23

MSL3
0.12
0.06
0
-1000 0 1000
0.00056 0.24

FAAP24
0.08
0.04
0
-1000 0 1000
6.9e-05 0.16

HYCC2
0.06
0.03
0
-1000 0 1000
6.6e-05 0.2

ENSG00000272009
0.06
0.03
0
-1000 0 1000
0.00013 0.22

ENSG00000290960
0.05
0.025
0
-1000 0 1000
2.2e-05 0.099

CHMP4C
0.12
0.06
0
-1000 0 1000
5.7e-05 0.19

ST8SIA6-AS1
0.05
0.025
0
-1000 0 1000
5.6e-06 0.087

ELOVL1
0.12
0.06
0
-1000 0 1000
0.00095 0.25

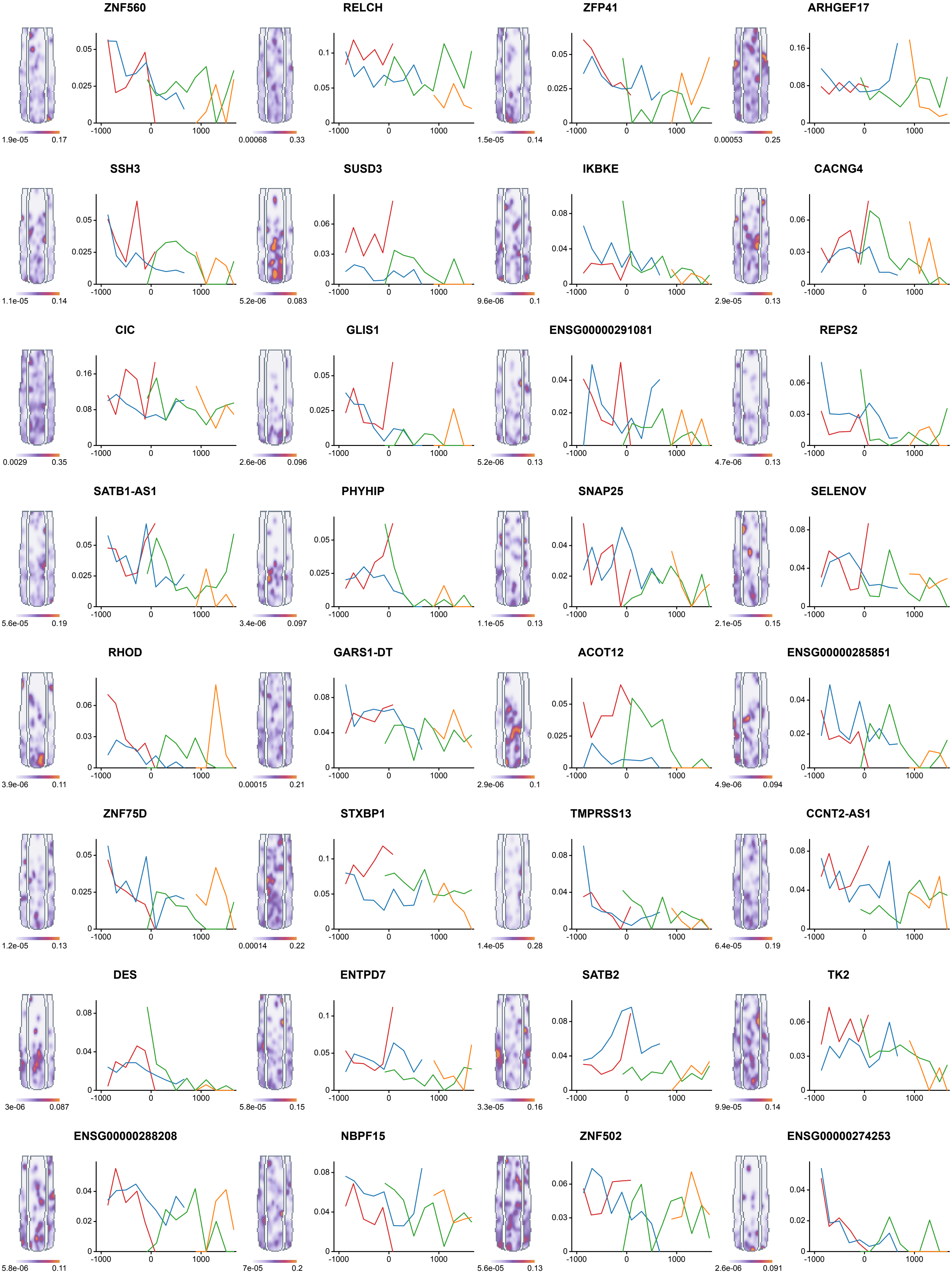

ZNF560
0.05
0.025
0
-1000 0 1000
1.9e-05 0.17
RELCH
0.1
0.05
0
-1000 0 1000
0.00068 0.33
ZFP41
0.05
0.025
0
-1000 0 1000
1.5e-05 0.14
ARHGEF17
0.16
0.08
0
-1000 0 1000
0.00053 0.25
SSH3
0.05
0.025
0
-1000 0 1000
1.1e-05 0.14
SUSD3
0.06
0.03
0
-1000 0 1000
5.2e-06 0.083
IKBKE
0.08
0.04
0
-1000 0 1000
9.6e-06 0.1
CACNG4
0.06
0.03
0
-1000 0 1000
2.9e-05 0.13
CIC
0.16
0.08
0
-1000 0 1000
0.0029 0.35
GLIS1
0.05
0.025
0
-1000 0 1000
2.6e-06 0.096
ENSG00000291081
0.04
0.02
0
-1000 0 1000
5.2e-06 0.13
REPS2
0.06
0.03
0
-1000 0 1000
4.7e-06 0.13
SATB1-AS1
0.05
0.025
0
-1000 0 1000
5.6e-05 0.19
PHYHIP
0.05
0.025
0
-1000 0 1000
3.4e-06 0.097
SNAP25
0.04
0.02
0
-1000 0 1000
1.1e-05 0.13
SELENOV
0.08
0.04
0
-1000 0 1000
2.1e-05 0.15
RHOD
0.06
0.03
0
-1000 0 1000
3.9e-06 0.11
GARS1-DT
0.08
0.04
0
-1000 0 1000
0.00015 0.21
ACOT12
0.05
0.025
0
-1000 0 1000
2.9e-06 0.1
ENSG00000285851
0.04
0.02
0
-1000 0 1000
4.9e-06 0.094
ZNF75D
0.05
0.025
0
-1000 0 1000
1.2e-05 0.13
STXBP1
0.1
0.05
0
-1000 0 1000
0.00014 0.22
TMPRSS13
0.08
0.04
0
-1000 0 1000
1.4e-05 0.28
CCNT2-AS1
0.08
0.04
0
-1000 0 1000
6.4e-05 0.19
DES
0.08
0.04
0
-1000 0 1000
3e-06 0.087
ENTPD7
0.1
0.05
0
-1000 0 1000
5.8e-05 0.15
SATB2
0.08
0.04
0
-1000 0 1000
3.3e-05 0.16
TK2
0.06
0.03
0
-1000 0 1000
9.9e-05 0.14
ENSG00000288208
0.04
0.02
0
-1000 0 1000
5.8e-06 0.11
NBPF15
0.08
0.04
0
-1000 0 1000
7e-05 0.2
ZNF502
0.06
0.03
0
-1000 0 1000
5.6e-05 0.13
ENSG00000274253
0.04
0.02
0
-1000 0 1000
2.6e-06 0.091

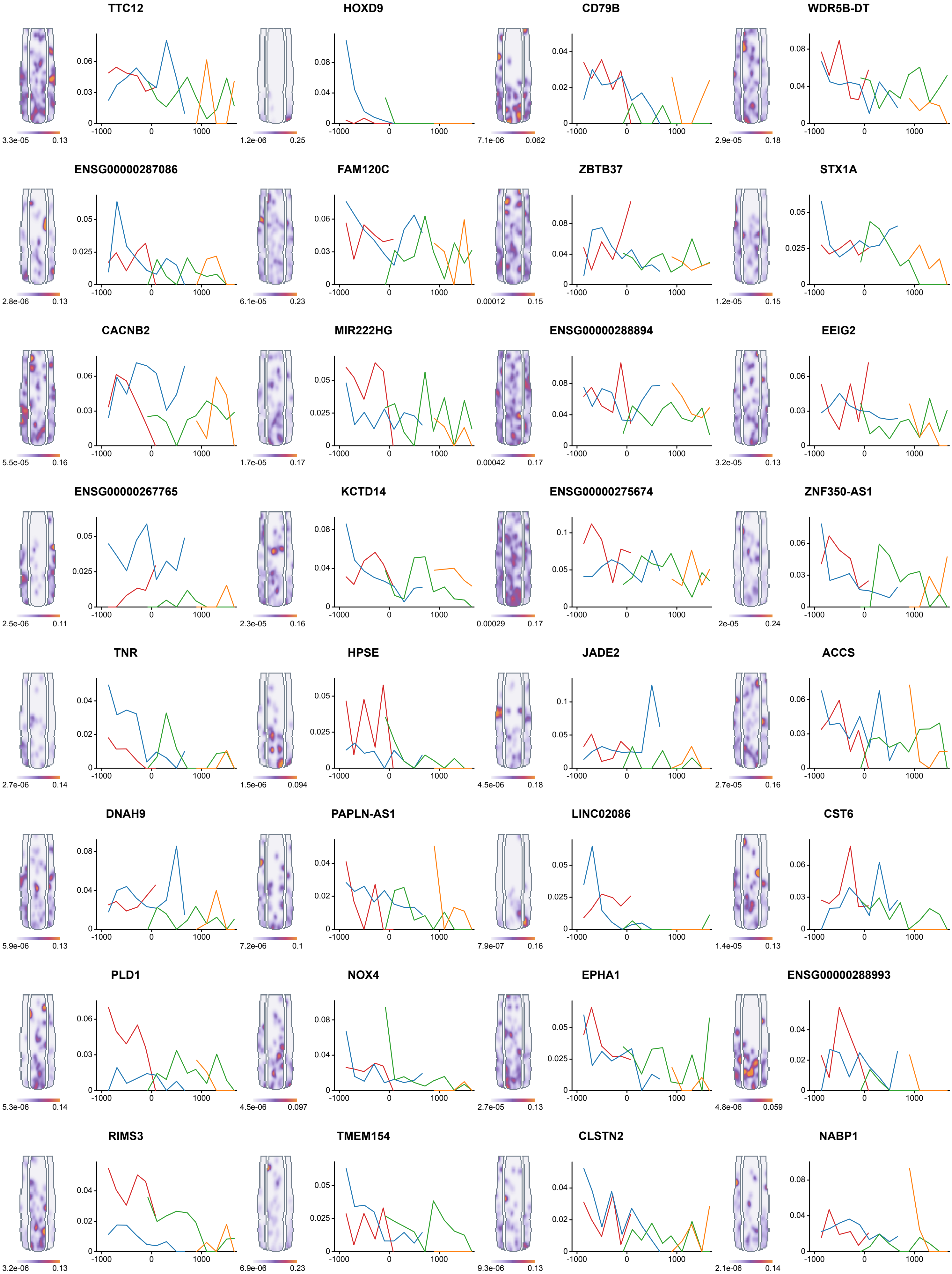

TTC12
0.06 0.03 0
-1000 0 1000
3.3e-05 0.13
HOXD9
0.08 0.04 0
-1000 0 1000
1.2e-06 0.25
CD79B
0.04 0.02 0
-1000 0 1000
7.1e-06 0.062
WDR5B-DT
0.08 0.04 0
-1000 0 1000
2.9e-05 0.18
ENSG00000287086
0.05 0.025 0
-1000 0 1000
2.8e-06 0.13
FAM120C
0.06 0.03 0
-1000 0 1000
6.1e-05 0.23
ZBTB37
0.08 0.04 0
-1000 0 1000
0.00012 0.15
STX1A
0.05 0.025 0
-1000 0 1000
1.2e-05 0.15
CACNB2
0.06 0.03 0
-1000 0 1000
5.5e-05 0.16
MIR222HG
0.05 0.025 0
-1000 0 1000
1.7e-05 0.17
ENSG00000288894
0.08 0.04 0
-1000 0 1000
0.00042 0.17
EEIG2
0.06 0.03 0
-1000 0 1000
3.2e-05 0.13
ENSG00000267765
0.05 0.025 0
-1000 0 1000
2.5e-06 0.11
KCTD14
0.08 0.04 0
-1000 0 1000
2.3e-05 0.16
ENSG00000275674
0.1 0.05 0
-1000 0 1000
0.00029 0.17
ZNF350-AS1
0.06 0.03 0
-1000 0 1000
2e-05 0.24
TNR
0.04 0.02 0
-1000 0 1000
2.7e-06 0.14
HPSE
0.05 0.025 0
-1000 0 1000
1.5e-06 0.094
JADE2
0.1 0.05 0
-1000 0 1000
4.5e-06 0.18
ACCS
0.06 0.03 0
-1000 0 1000
2.7e-05 0.16
DNAH9
0.08 0.04 0
-1000 0 1000
5.9e-06 0.13
PAPLN-AS1
0.04 0.02 0
-1000 0 1000
7.2e-06 0.1
LINC02086
0.05 0.025 0
-1000 0 1000
7.9e-07 0.16
CST6
0.06 0.03 0
-1000 0 1000
1.4e-05 0.13
PLD1
0.06 0.03 0
-1000 0 1000
5.3e-06 0.14
NOX4
0.08 0.04 0
-1000 0 1000
4.5e-06 0.097
EPHA1
0.05 0.025 0
-1000 0 1000
2.7e-05 0.13
ENSG00000288993
0.04 0.02 0
-1000 0 1000
4.8e-06 0.059
RIMS3
0.04 0.02 0
-1000 0 1000
3.2e-06 0.13
TMEM154
0.05 0.025 0
-1000 0 1000
6.9e-06 0.23
CLSTN2
0.04 0.02 0
-1000 0 1000
9.3e-06 0.13
NABP1
0.08 0.04 0
-1000 0 1000
2.1e-06 0.14

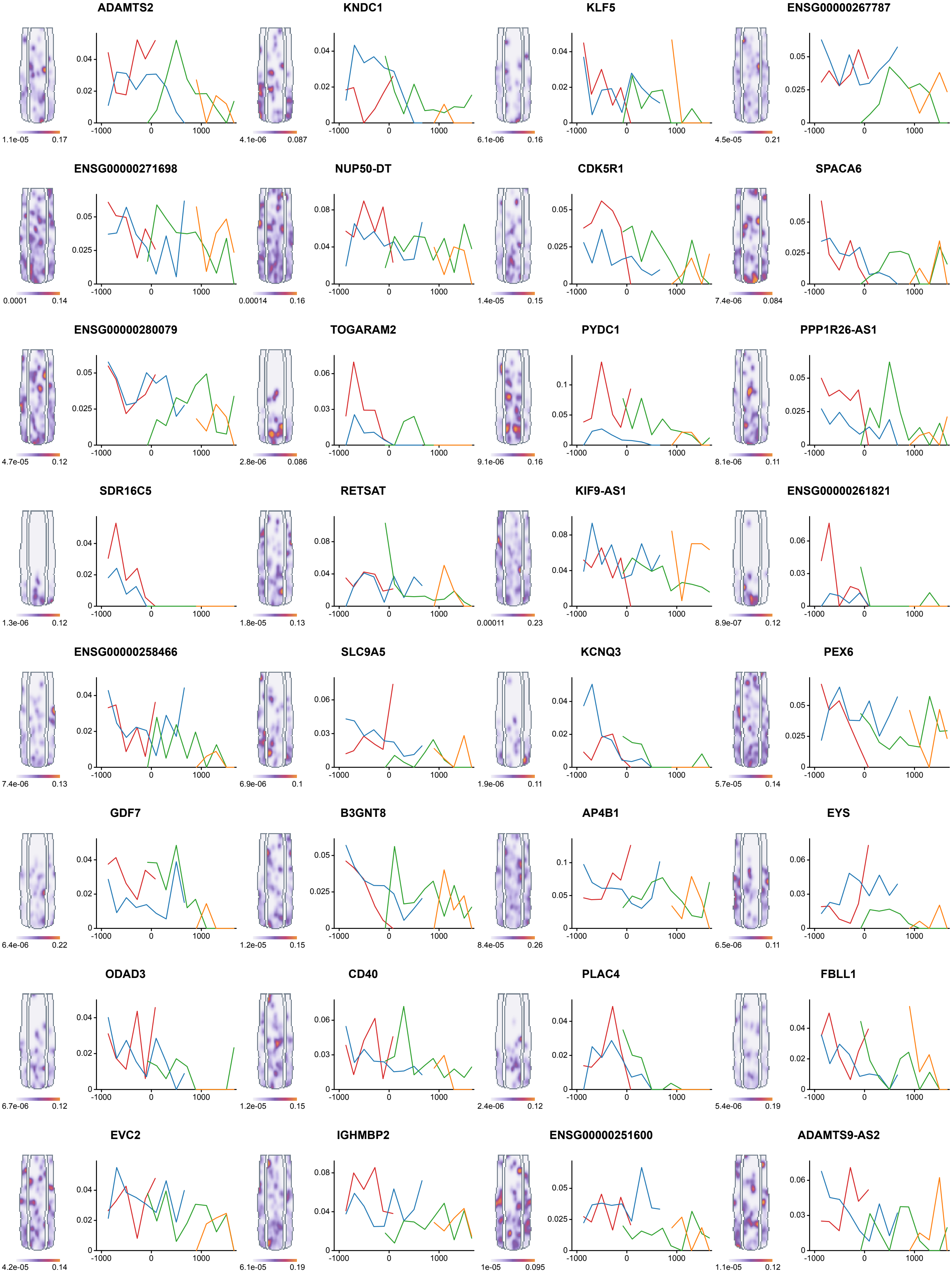

ADAMTS2
0.04
0.02
0
-1000 0 1000
1.1e-05 0.17

KNDC1
0.04
0.02
0
-1000 0 1000
4.1e-06 0.087

KLF5
0.04
0.02
0
-1000 0 1000
6.1e-06 0.16

ENSG00000267787
0.05
0.025
0
-1000 0 1000
4.5e-05 0.21

ENSG00000271698
0.05
0.025
0
-1000 0 1000
0.0001 0.14

NUP50-DT
0.08
0.04
0
-1000 0 1000
0.00014 0.16

CDK5R1
0.05
0.025
0
-1000 0 1000
1.4e-05 0.15

SPACA6
0.05
0.025
0
-1000 0 1000
7.4e-06 0.084

ENSG00000280079
0.05
0.025
0
-1000 0 1000
4.7e-05 0.12

TOGARAM2
0.06
0.03
0
-1000 0 1000
2.8e-06 0.086

PYDC1
0.1
0.05
0
-1000 0 1000
9.1e-06 0.16

PPP1R26-AS1
0.05
0.025
0
-1000 0 1000
8.1e-06 0.11

SDR16C5
0.04
0.02
0
-1000 0 1000
1.3e-06 0.12

RETSAT
0.08
0.04
0
-1000 0 1000
1.8e-05 0.13

KIF9-AS1
0.08
0.04
0
-1000 0 1000
0.00011 0.23

ENSG00000261821
0.06
0.03
0
-1000 0 1000
8.9e-07 0.12

ENSG00000258466
0.04
0.02
0
-1000 0 1000
7.4e-06 0.13

SLC9A5
0.06
0.03
0
-1000 0 1000
6.9e-06 0.1

KCNQ3
0.04
0.02
0
-1000 0 1000
1.9e-06 0.11

PEX6
0.05
0.025
0
-1000 0 1000
5.7e-05 0.14

GDF7
0.04
0.02
0
-1000 0 1000
6.4e-06 0.22

B3GNT8
0.05
0.025
0
-1000 0 1000
1.2e-05 0.15

AP4B1
0.1
0.05
0
-1000 0 1000
8.4e-05 0.26

EYS
0.06
0.03
0
-1000 0 1000
6.5e-06 0.11

ODAD3
0.04
0.02
0
-1000 0 1000
6.7e-06 0.12

CD40
0.06
0.03
0
-1000 0 1000
1.2e-05 0.15

PLAC4
0.04
0.02
0
-1000 0 1000
2.4e-06 0.12

FBLL1
0.04
0.02
0
-1000 0 1000
5.4e-06 0.19

EVC2
0.04
0.02
0
-1000 0 1000
4.2e-05 0.14

IGHMBP2
0.08
0.04
0
-1000 0 1000
6.1e-05 0.19

ENSG00000251600
0.05
0.025
0
-1000 0 1000
1e-05 0.095

ADAMTS9-AS2
0.06
0.03
0
-1000 0 1000
1.1e-05 0.12

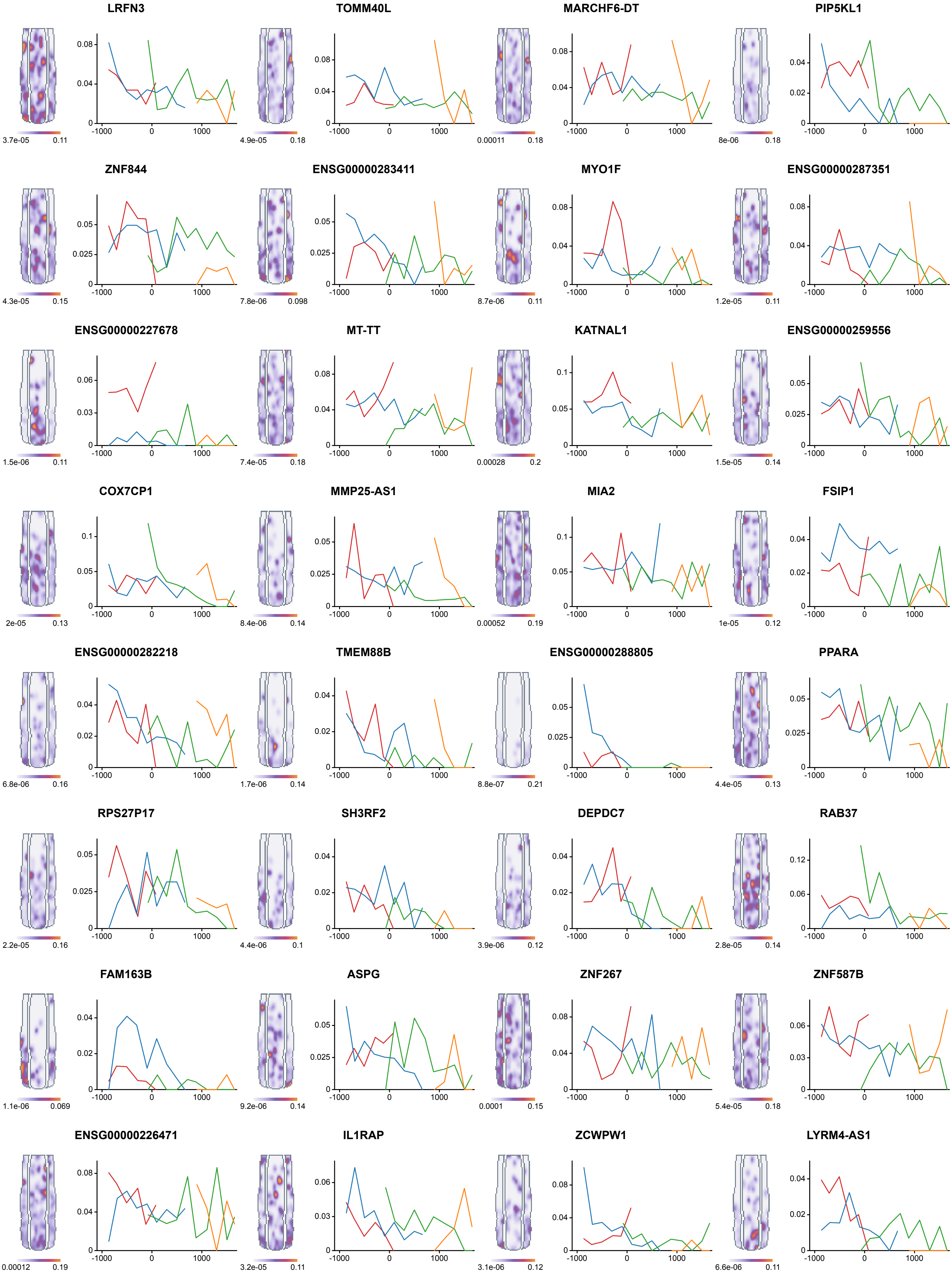

LRFN3
0.08 0.04 0
-1000 0 1000
3.7e-05 0.11

TOMM40L
0.08 0.04 0
-1000 0 1000
4.9e-05 0.18

MARCHF6-DT
0.08 0.04 0
-1000 0 1000
0.00011 0.18

PIP5KL1
0.04 0.02 0
-1000 0 1000
8e-06 0.18

ZNF844
0.05 0.025 0
-1000 0 1000
4.3e-05 0.15

ENSG00000283411
0.05 0.025 0
-1000 0 1000
7.8e-06 0.098

MYO1F
0.08 0.04 0
-1000 0 1000
8.7e-06 0.11

ENSG00000287351
0.08 0.04 0
-1000 0 1000
1.2e-05 0.11

ENSG00000227678
0.06 0.03 0
-1000 0 1000
1.5e-06 0.11

MT-TT
0.08 0.04 0
-1000 0 1000
7.4e-05 0.18

KATNAL1
0.1 0.05 0
-1000 0 1000
0.00028 0.2

ENSG00000259556
0.05 0.025 0
-1000 0 1000
1.5e-05 0.14

COX7CP1
0.1 0.05 0
-1000 0 1000
2e-05 0.13

MMP25-AS1
0.05 0.025 0
-1000 0 1000
8.4e-06 0.14

MIA2
0.1 0.05 0
-1000 0 1000
0.00052 0.19

FSIP1
0.04 0.02 0
-1000 0 1000
1e-05 0.12

ENSG00000282218
0.04 0.02 0
-1000 0 1000
6.8e-06 0.16

TMEM88B
0.04 0.02 0
-1000 0 1000
1.7e-06 0.14

ENSG00000288805
0.05 0.025 0
-1000 0 1000
8.8e-07 0.21

PPARA
0.05 0.025 0
-1000 0 1000
4.4e-05 0.13

RPS27P17
0.05 0.025 0
-1000 0 1000
2.2e-05 0.16

SH3RF2
0.04 0.02 0
-1000 0 1000
4.4e-06 0.1

DEPDC7
0.04 0.02 0
-1000 0 1000
3.9e-06 0.12

RAB37
0.12 0.06 0
-1000 0 1000
2.8e-05 0.14

FAM163B
0.04 0.02 0
-1000 0 1000
1.1e-06 0.069

ASPG
0.05 0.025 0
-1000 0 1000
9.2e-06 0.14

ZNF267
0.08 0.04 0
-1000 0 1000
0.0001 0.15

ZNF587B
0.06 0.03 0
-1000 0 1000
5.4e-05 0.18

ENSG00000226471
0.08 0.04 0
-1000 0 1000
0.00012 0.19

IL1RAP
0.06 0.03 0
-1000 0 1000
3.2e-05 0.11

ZCWPW1
0.08 0.04 0
-1000 0 1000
3.1e-06 0.12

LYRM4-AS1
0.04 0.02 0
-1000 0 1000
6.6e-06 0.11

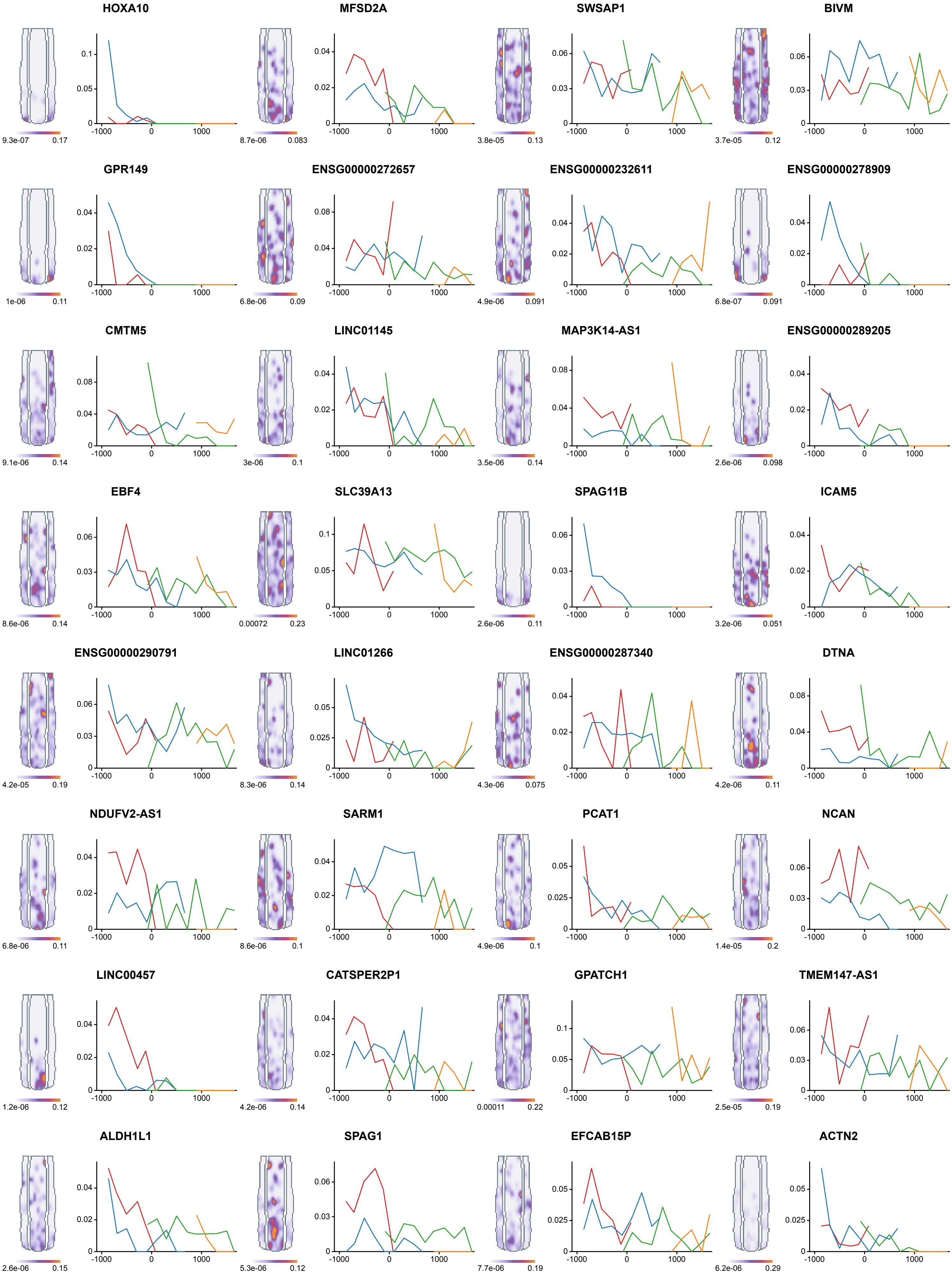

HOXA10
0.1
0.05
0
-1000 0 1000
9.3e-07 0.17
MFSD2A
0.04
0.02
0
-1000 0 1000
8.7e-06 0.083
SWSAP1
0.06
0.03
0
-1000 0 1000
3.8e-05 0.13
BIVM
0.06
0.03
0
-1000 0 1000
3.7e-05 0.12
GPR149
0.04
0.02
0
-1000 0 1000
1e-06 0.11
ENSG00000272657
0.08
0.04
0
-1000 0 1000
6.8e-06 0.09
ENSG00000232611
0.04
0.02
0
-1000 0 1000
4.9e-06 0.091
ENSG00000278909
0.04
0.02
0
-1000 0 1000
6.8e-07 0.091
CMTM5
0.08
0.04
0
-1000 0 1000
9.1e-06 0.14
LINC01145
0.04
0.02
0
-1000 0 1000
3e-06 0.1
MAP3K14-AS1
0.08
0.04
0
-1000 0 1000
3.5e-06 0.14
ENSG00000289205
0.04
0.02
0
-1000 0 1000
2.6e-06 0.098
EBF4
0.06
0.03
0
-1000 0 1000
8.6e-06 0.14
SLC39A13
0.1
0.05
0
-1000 0 1000
0.00072 0.23
SPAG11B
0.06
0.03
0
-1000 0 1000
2.6e-06 0.11
ICAM5
0.04
0.02
0
-1000 0 1000
3.2e-06 0.051
ENSG00000290791
0.06
0.03
0
-1000 0 1000
4.2e-05 0.19
LINC01266
0.05
0.025
0
-1000 0 1000
8.3e-06 0.14
ENSG00000287340
0.04
0.02
0
-1000 0 1000
4.3e-06 0.075
DTNA
0.08
0.04
0
-1000 0 1000
4.2e-06 0.11
NDUFV2-AS1
0.04
0.02
0
-1000 0 1000
6.8e-06 0.11
SARM1
0.04
0.02
0
-1000 0 1000
8.6e-06 0.1
PCAT1
0.05
0.025
0
-1000 0 1000
4.9e-06 0.1
NCAN
0.06
0.03
0
-1000 0 1000
1.4e-05 0.2
LINC00457
0.04
0.02
0
-1000 0 1000
1.2e-06 0.12
CATSPER2P1
0.04
0.02
0
-1000 0 1000
4.2e-06 0.14
GPATCH1
0.1
0.05
0
-1000 0 1000
0.00011 0.22
TMEM147-AS1
0.06
0.03
0
-1000 0 1000
2.5e-05 0.19
ALDH1L1
0.04
0.02
0
-1000 0 1000
2.6e-06 0.15
SPAG1
0.06
0.03
0
-1000 0 1000
5.3e-06 0.12
EFCAB15P
0.05
0.025
0
-1000 0 1000
7.7e-06 0.19
ACTN2
0.05
0.025
0
-1000 0 1000
6.2e-06 0.29

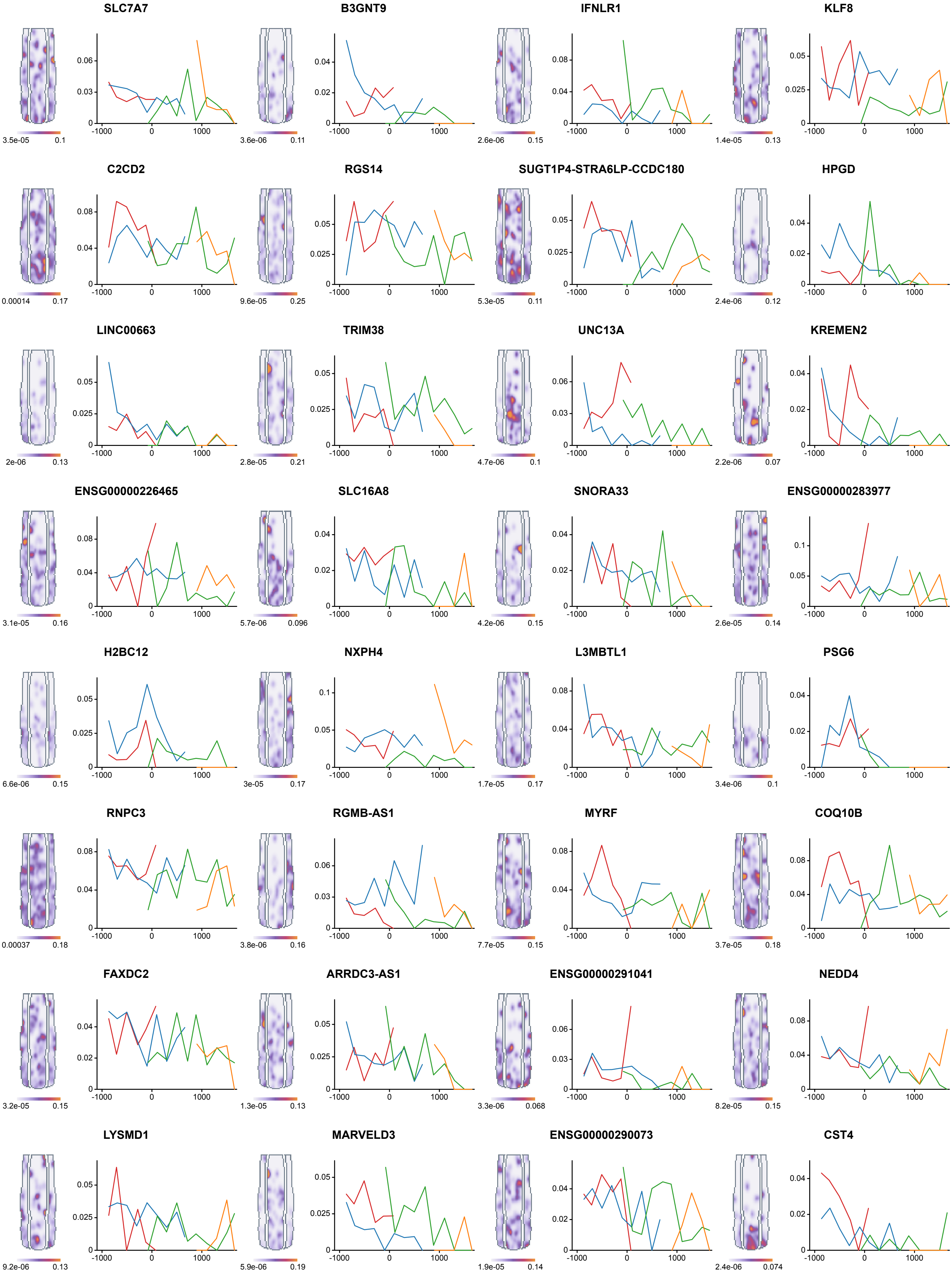

SLC7A7
0.06
0.03
0
-1000 0 1000
3.5e-05 0.1

B3GNT9
0.04
0.02
0
-1000 0 1000
3.6e-06 0.11

IFNLR1
0.08
0.04
0
-1000 0 1000
2.6e-06 0.15

KLF8
0.05
0.025
0
-1000 0 1000
1.4e-05 0.13

C2CD2
0.08
0.04
0
-1000 0 1000
0.00014 0.17

RGS14
0.05
0.025
0
-1000 0 1000
9.6e-05 0.25

SUGT1P4-STRA6LP-CCDC180
0.05
0.025
0
-1000 0 1000
5.3e-05 0.11

HPGD
0.04
0.02
0
-1000 0 1000
2.4e-06 0.12

LINC00663
0.05
0.025
0
-1000 0 1000
2e-06 0.13

TRIM38
0.05
0.025
0
-1000 0 1000
2.8e-05 0.21

UNC13A
0.06
0.03
0
-1000 0 1000
4.7e-06 0.1

KREMEN2
0.04
0.02
0
-1000 0 1000
2.2e-06 0.07

ENSG00000226465
0.08
0.04
0
-1000 0 1000
3.1e-05 0.16

SLC16A8
0.04
0.02
0
-1000 0 1000
5.7e-06 0.096

SNORA33
0.04
0.02
0
-1000 0 1000
4.2e-06 0.15

ENSG00000283977
0.1
0.05
0
-1000 0 1000
2.6e-05 0.14

H2BC12
0.05
0.025
0
-1000 0 1000
6.6e-06 0.15

NXPH4
0.1
0.05
0
-1000 0 1000
3e-05 0.17

L3MBTL1
0.08
0.04
0
-1000 0 1000
1.7e-05 0.17

PSG6
0.04
0.02
0
-1000 0 1000
3.4e-06 0.1

RNPC3
0.08
0.04
0
-1000 0 1000
0.00037 0.18

RGMB-AS1
0.06
0.03
0
-1000 0 1000
3.8e-06 0.16

MYRF
0.08
0.04
0
-1000 0 1000
7.7e-05 0.15

COQ10B
0.08
0.04
0
-1000 0 1000
3.7e-05 0.18

FAXDC2
0.04
0.02
0
-1000 0 1000
3.2e-05 0.15

ARRDC3-AS1
0.05
0.025
0
-1000 0 1000
1.3e-05 0.13

ENSG00000291041
0.06
0.03
0
-1000 0 1000
3.3e-06 0.068

NEDD4
0.08
0.04
0
-1000 0 1000
8.2e-05 0.15

LYSMD1
0.05
0.025
0
-1000 0 1000
9.2e-06 0.13

MARVELD3
0.05
0.025
0
-1000 0 1000
5.9e-06 0.19

ENSG00000290073
0.04
0.02
0
-1000 0 1000
1.9e-05 0.14

CST4
0.04
0.02
0
-1000 0 1000
2.4e-06 0.074

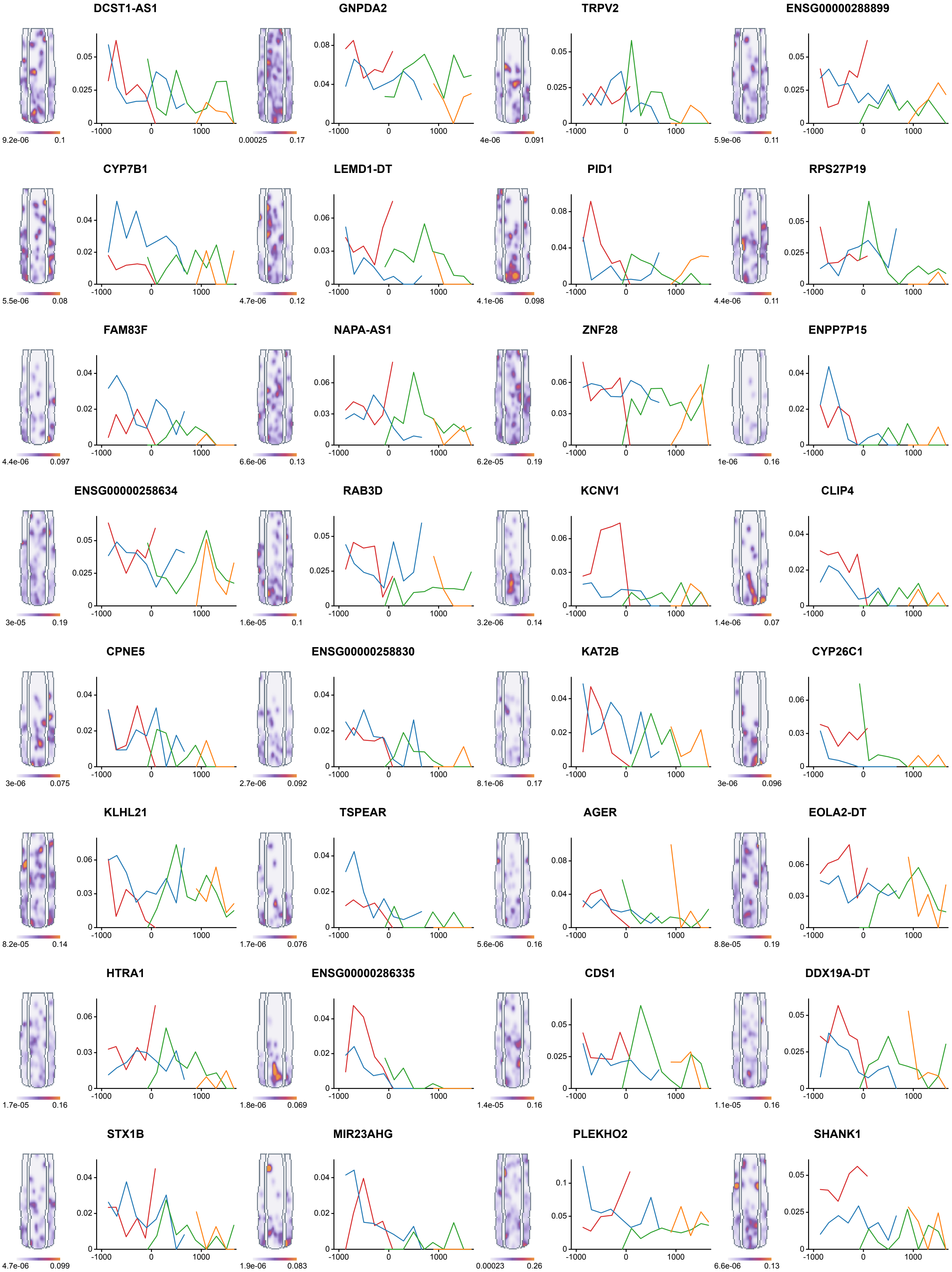

DCST1-AS1
0.05
0.025
0
-1000 0 1000
9.2e-06 0.1

GNPDA2
0.08
0.04
0
-1000 0 1000
0.00025 0.17

TRPV2
0.05
0.025
0
-1000 0 1000
4e-06 0.091

ENSG00000288899
0.05
0.025
0
-1000 0 1000
5.9e-06 0.11

CYP7B1
0.04
0.02
0
-1000 0 1000
5.5e-06 0.08

LEMD1-DT
0.06
0.03
0
-1000 0 1000
4.7e-06 0.12

PID1
0.08
0.04
0
-1000 0 1000
4.1e-06 0.098

RPS27P19
0.05
0.025
0
-1000 0 1000
4.4e-06 0.11

FAM83F
0.04
0.02
0
-1000 0 1000
4.4e-06 0.097

NAPA-AS1
0.06
0.03
0
-1000 0 1000
6.6e-06 0.13

ZNF28
0.06
0.03
0
-1000 0 1000
6.2e-05 0.19

ENPP7P15
0.04
0.02
0
-1000 0 1000
1e-06 0.16

ENSG00000258634
0.05
0.025
0
-1000 0 1000
3e-05 0.19

RAB3D
0.05
0.025
0
-1000 0 1000
1.6e-05 0.1

KCNV1
0.06
0.03
0
-1000 0 1000
3.2e-06 0.14

CLIP4
0.04
0.02
0
-1000 0 1000
1.4e-06 0.07

CPNE5
0.04
0.02
0
-1000 0 1000
3e-06 0.075

ENSG00000258830
0.04
0.02
0
-1000 0 1000
2.7e-06 0.092

KAT2B
0.04
0.02
0
-1000 0 1000
8.1e-06 0.17

CYP26C1
0.06
0.03
0
-1000 0 1000
3e-06 0.096

KLHL21
0.06
0.03
0
-1000 0 1000
8.2e-05 0.14

TSPEAR
0.04
0.02
0
-1000 0 1000
1.7e-06 0.076

AGER
0.08
0.04
0
-1000 0 1000
5.6e-06 0.16

EOLA2-DT
0.06
0.03
0
-1000 0 1000
8.8e-05 0.19

HTRA1
0.06
0.03
0
-1000 0 1000
1.7e-05 0.16

ENSG00000286335
0.04
0.02
0
-1000 0 1000
1.8e-06 0.069

CDS1
0.05
0.025
0
-1000 0 1000
1.4e-05 0.16

DDX19A-DT
0.05
0.025
0
-1000 0 1000
1.1e-05 0.16

STX1B
0.04
0.02
0
-1000 0 1000
4.7e-06 0.099

MIR23AHG
0.04
0.02
0
-1000 0 1000
1.9e-06 0.083

PLEKHO2
0.1
0.05
0
-1000 0 1000
0.00023 0.26

SHANK1
0.05
0.025
0
-1000 0 1000
6.6e-06 0.13

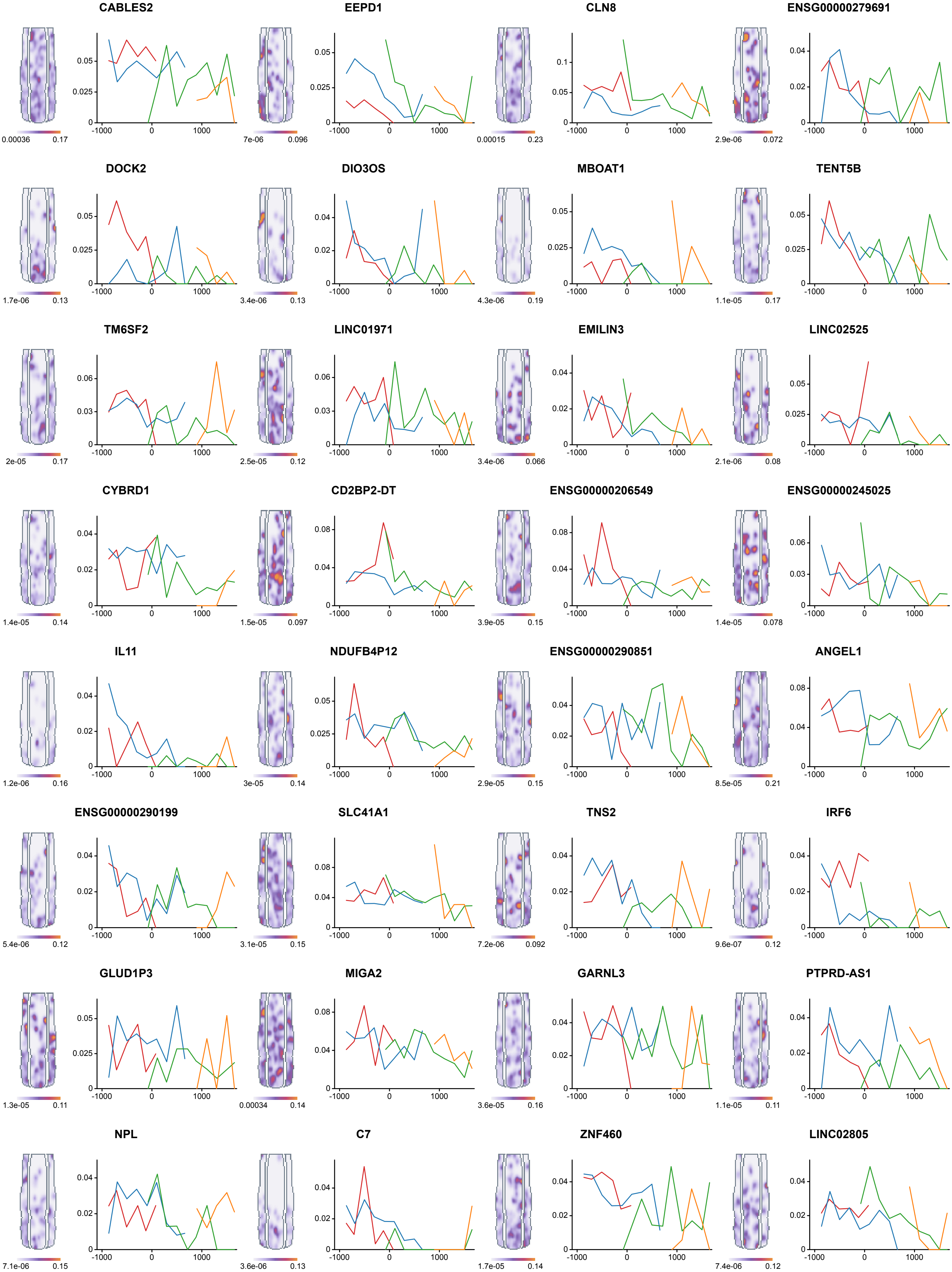

CABLES2
0.05
0.025
0
-1000 0 1000
0.00036 0.17
EEPD1
0.05
0.025
0
-1000 0 1000
7e-06 0.096
CLN8
0.1
0.05
0
-1000 0 1000
0.00015 0.23
ENSG00000279691
0.04
0.02
0
-1000 0 1000
2.9e-06 0.072
DOCK2
0.05
0.025
0
-1000 0 1000
1.7e-06 0.13
DIO3OS
0.04
0.02
0
-1000 0 1000
3.4e-06 0.13
MBOAT1
0.05
0.025
0
-1000 0 1000
4.3e-06 0.19
TENT5B
0.05
0.025
0
-1000 0 1000
1.1e-05 0.17
TM6SF2
0.06
0.03
0
-1000 0 1000
2e-05 0.17
LINC01971
0.06
0.03
0
-1000 0 1000
2.5e-05 0.12
EMILIN3
0.04
0.02
0
-1000 0 1000
3.4e-06 0.066
LINC02525
0.05
0.025
0
-1000 0 1000
2.1e-06 0.08
CYBRD1
0.04
0.02
0
-1000 0 1000
1.4e-05 0.14
CD2BP2-DT
0.08
0.04
0
-1000 0 1000
1.5e-05 0.097
ENSG00000206549
0.08
0.04
0
-1000 0 1000
3.9e-05 0.15
ENSG00000245025
0.06
0.03
0
-1000 0 1000
1.4e-05 0.078
IL11
0.04
0.02
0
-1000 0 1000
1.2e-06 0.16
NDUFB4P12
0.05
0.025
0
-1000 0 1000
3e-05 0.14
ENSG00000290851
0.04
0.02
0
-1000 0 1000
2.9e-05 0.15
ANGEL1
0.08
0.04
0
-1000 0 1000
8.5e-05 0.21
ENSG00000290199
0.04
0.02
0
-1000 0 1000
5.4e-06 0.12
SLC41A1
0.08
0.04
0
-1000 0 1000
3.1e-05 0.15
TNS2
0.04
0.02
0
-1000 0 1000
7.2e-06 0.092
IRF6
0.04
0.02
0
-1000 0 1000
9.6e-07 0.12
GLUD1P3
0.05
0.025
0
-1000 0 1000
1.3e-05 0.11
MIGA2
0.08
0.04
0
-1000 0 1000
0.00034 0.14
GARNL3
0.04
0.02
0
-1000 0 1000
3.6e-05 0.16
PTPRD-AS1
0.04
0.02
0
-1000 0 1000
1.1e-05 0.11
NPL
0.04
0.02
0
-1000 0 1000
7.1e-06 0.15
C7
0.04
0.02
0
-1000 0 1000
3.6e-06 0.13
ZNF460
0.04
0.02
0
-1000 0 1000
1.7e-05 0.14
LINC02805
0.04
0.02
0
-1000 0 1000
7.4e-06 0.12

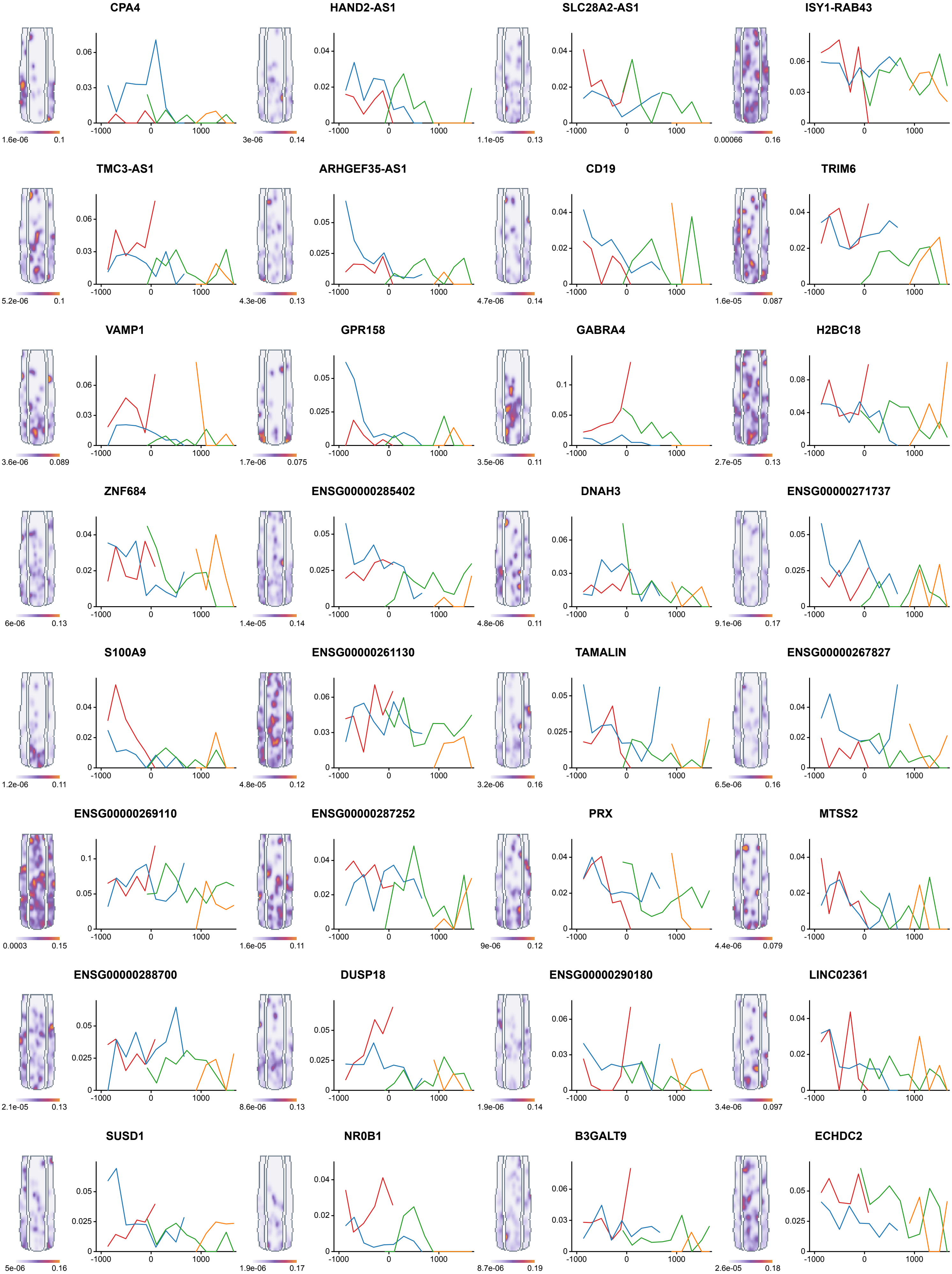

CPA4
0.06 0.03 0
-1000 0 1000
1.6e-06 0.1
HAND2-AS1
0.04 0.02 0
-1000 0 1000
3e-06 0.14
SLC28A2-AS1
0.04 0.02 0
-1000 0 1000
1.1e-05 0.13
ISY1-RAB43
0.06 0.03 0
-1000 0 1000
0.00066 0.16
TMC3-AS1
0.06 0.03 0
-1000 0 1000
5.2e-06 0.1
ARHGEF35-AS1
0.05 0.025 0
-1000 0 1000
4.3e-06 0.13
CD19
0.04 0.02 0
-1000 0 1000
4.7e-06 0.14
TRIM6
0.04 0.02 0
-1000 0 1000
1.6e-05 0.087
VAMP1
0.06 0.03 0
-1000 0 1000
3.6e-06 0.089
GPR158
0.05 0.025 0
-1000 0 1000
1.7e-06 0.075
GABRA4
0.1 0.05 0
-1000 0 1000
3.5e-06 0.11
H2BC18
0.08 0.04 0
-1000 0 1000
2.7e-05 0.13
ZNF684
0.04 0.02 0
-1000 0 1000
6e-06 0.13
ENSG00000285402
0.05 0.025 0
-1000 0 1000
1.4e-05 0.14
DNAH3
0.06 0.03 0
-1000 0 1000
4.8e-06 0.11
ENSG00000271737
0.05 0.025 0
-1000 0 1000
9.1e-06 0.17
S100A9
0.04 0.02 0
-1000 0 1000
1.2e-06 0.11
ENSG00000261130
0.06 0.03 0
-1000 0 1000
4.8e-05 0.12
TAMALIN
0.05 0.025 0
-1000 0 1000
3.2e-06 0.16
ENSG00000267827
0.04 0.02 0
-1000 0 1000
6.5e-06 0.16
ENSG00000269110
0.1 0.05 0
-1000 0 1000
0.0003 0.15
ENSG00000287252
0.04 0.02 0
-1000 0 1000
1.6e-05 0.11
PRX
0.04 0.02 0
-1000 0 1000
9e-06 0.12
MTSS2
0.04 0.02 0
-1000 0 1000
4.4e-06 0.079
ENSG00000288700
0.05 0.025 0
-1000 0 1000
2.1e-05 0.13
DUSP18
0.05 0.025 0
-1000 0 1000
8.6e-06 0.13
ENSG00000290180
0.06 0.03 0
-1000 0 1000
1.9e-06 0.14
LINC02361
0.04 0.02 0
-1000 0 1000
3.4e-06 0.097
SUSD1
0.05 0.025 0
-1000 0 1000
5e-06 0.16
NR0B1
0.04 0.02 0
-1000 0 1000
1.9e-06 0.17
B3GALT9
0.06 0.03 0
-1000 0 1000
8.7e-06 0.19
ECHDC2
0.05 0.025 0
-1000 0 1000
2.6e-05 0.18

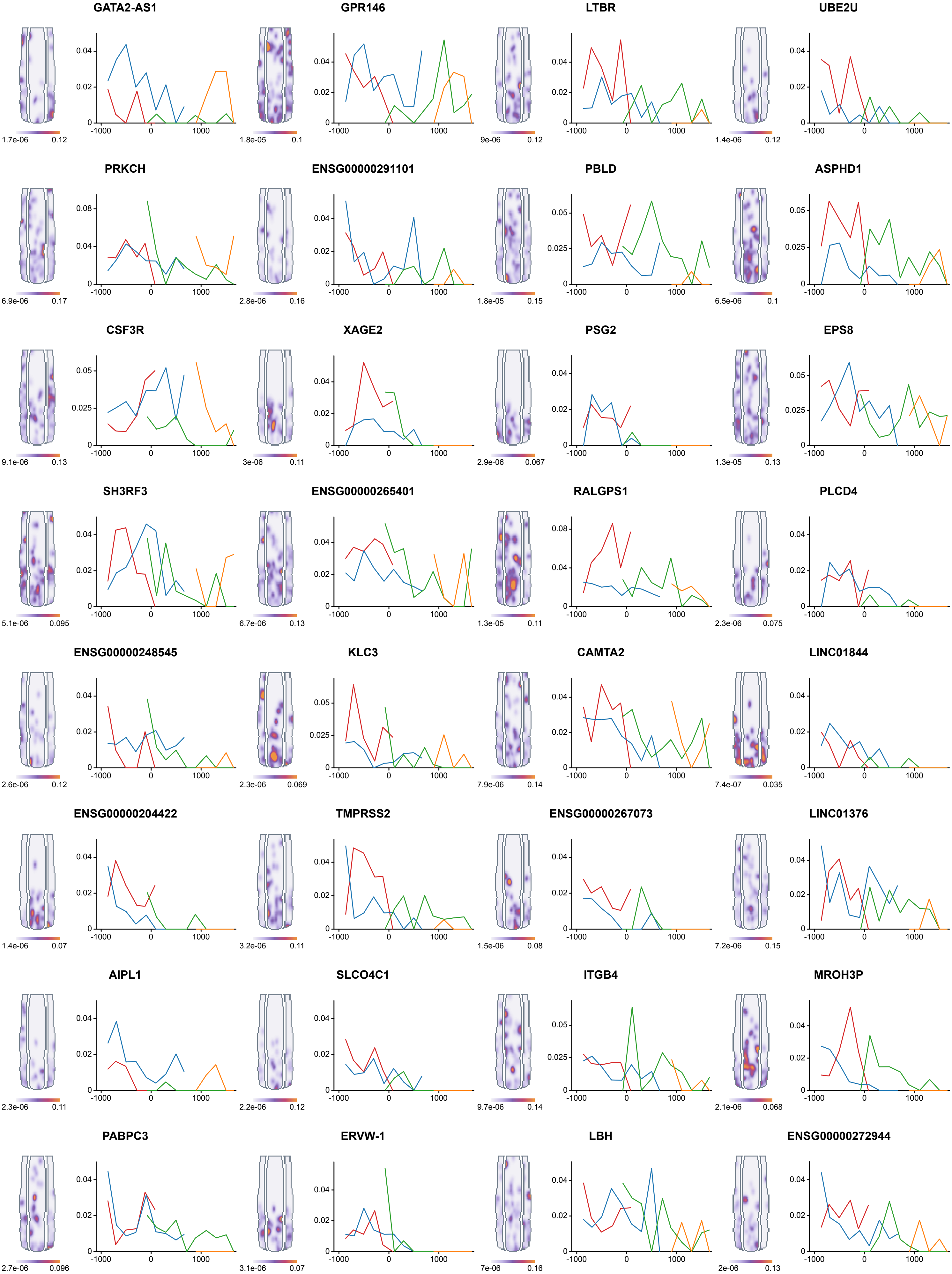

GATA2-AS1
0.04
0.02
0
-1000 0 1000
1.7e-06 0.12

GPR146
0.04
0.02
0
-1000 0 1000
1.8e-05 0.1

LTBR
0.04
0.02
0
-1000 0 1000
9e-06 0.12

UBE2U
0.04
0.02
0
-1000 0 1000
1.4e-06 0.12

PRKCH
0.08
0.04
0
-1000 0 1000
6.9e-06 0.17

ENSG00000291101
0.04
0.02
0
-1000 0 1000
2.8e-06 0.16

PBLD
0.05
0.025
0
-1000 0 1000
1.8e-05 0.15

ASPHD1
0.05
0.025
0
-1000 0 1000
6.5e-06 0.1

CSF3R
0.05
0.025
0
-1000 0 1000
9.1e-06 0.13

XAGE2
0.04
0.02
0
-1000 0 1000
3e-06 0.11

PSG2
0.04
0.02
0
-1000 0 1000
2.9e-06 0.067

EPS8
0.05
0.025
0
-1000 0 1000
1.3e-05 0.13

SH3RF3
0.04
0.02
0
-1000 0 1000
5.1e-06 0.095

ENSG00000265401
0.04
0.02
0
-1000 0 1000
6.7e-06 0.13

RALGPS1
0.08
0.04
0
-1000 0 1000
1.3e-05 0.11

PLCD4
0.04
0.02
0
-1000 0 1000
2.3e-06 0.075

ENSG00000248545
0.04
0.02
0
-1000 0 1000
2.6e-06 0.12

KLC3
0.05
0.025
0
-1000 0 1000
2.3e-06 0.069

CAMTA2
0.04
0.02
0
-1000 0 1000
7.9e-06 0.14

LINC01844
0.04
0.02
0
-1000 0 1000
7.4e-07 0.035

ENSG00000204422
0.04
0.02
0
-1000 0 1000
1.4e-06 0.07

TMPRSS2
0.04
0.02
0
-1000 0 1000
3.2e-06 0.11

ENSG00000267073
0.04
0.02
0
-1000 0 1000
1.5e-06 0.08

LINC01376
0.04
0.02
0
-1000 0 1000
7.2e-06 0.15

AIPL1
0.04
0.02
0
-1000 0 1000
2.3e-06 0.11

SLCO4C1
0.04
0.02
0
-1000 0 1000
2.2e-06 0.12

ITGB4
0.05
0.025
0
-1000 0 1000
9.7e-06 0.14

MROH3P
0.04
0.02
0
-1000 0 1000
2.1e-06 0.068

PABPC3
0.04
0.02
0
-1000 0 1000
2.7e-06 0.096

ERVW-1
0.04
0.02
0
-1000 0 1000
3.1e-06 0.07

LBH
0.04
0.02
0
-1000 0 1000
7e-06 0.16

ENSG00000272944
0.04
0.02
0
-1000 0 1000
2e-06 0.13

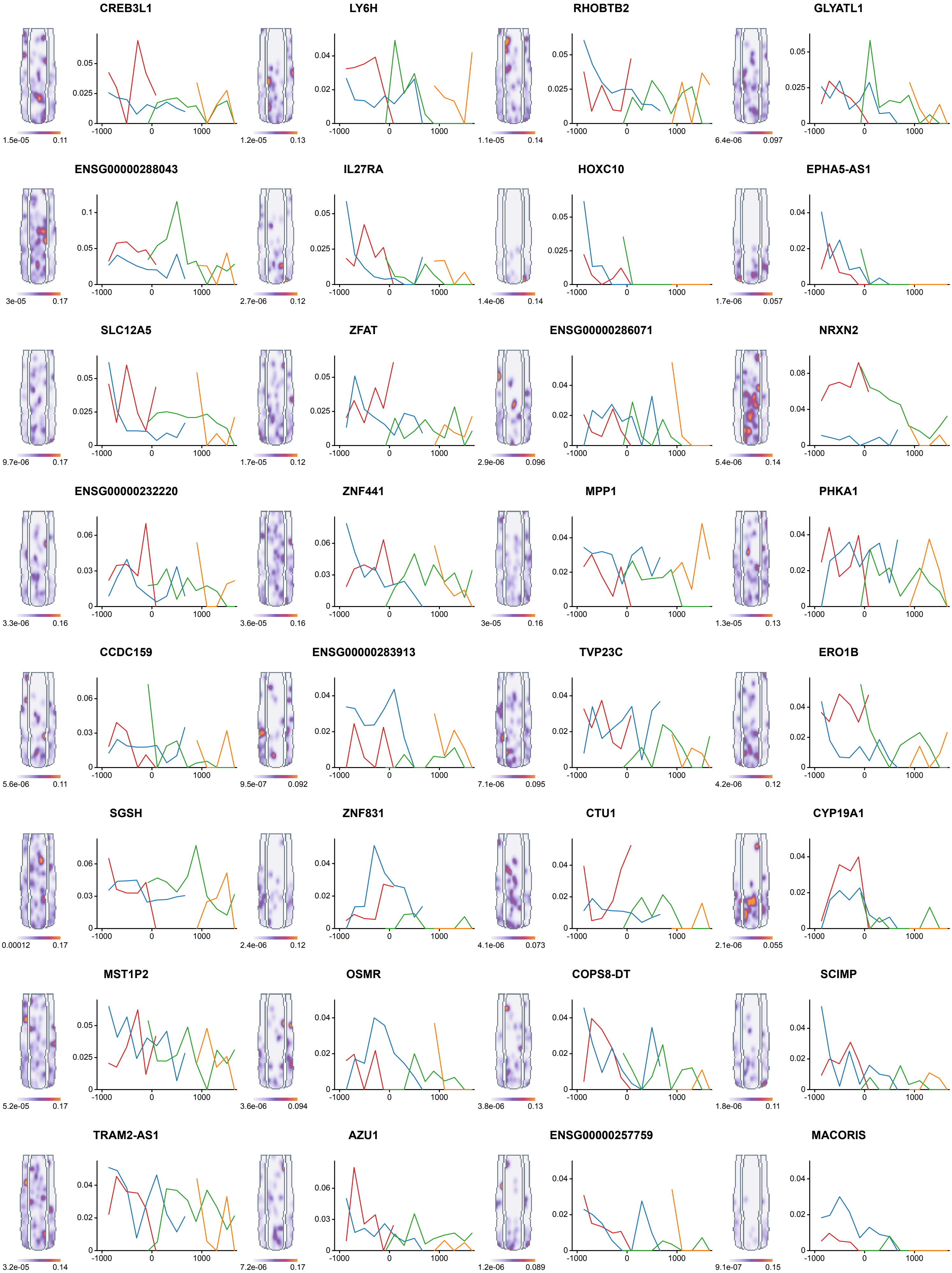

CREB3L1
0.05
0.025
0
-1000 0 1000
1.5e-05 0.11

LY6H
0.04
0.02
0
-1000 0 1000
1.2e-05 0.13

RHOBTB2
0.05
0.025
0
-1000 0 1000
1.1e-05 0.14

GLYATL1
0.05
0.025
0
-1000 0 1000
6.4e-06 0.097

ENSG00000288043
0.1
0.05
0
-1000 0 1000
3e-05 0.17

IL27RA
0.05
0.025
0
-1000 0 1000
2.7e-06 0.12

HOXC10
0.05
0.025
0
-1000 0 1000
1.4e-06 0.14

EPHA5-AS1
0.04
0.02
0
-1000 0 1000
1.7e-06 0.057

SLC12A5
0.05
0.025
0
-1000 0 1000
9.7e-06 0.17

ZFAT
0.05
0.025
0
-1000 0 1000
1.7e-05 0.12

ENSG00000286071
0.04
0.02
0
-1000 0 1000
2.9e-06 0.096

NRXN2
0.08
0.04
0
-1000 0 1000
5.4e-06 0.14

ENSG00000232220
0.06
0.03
0
-1000 0 1000
3.3e-06 0.16

ZNF441
0.06
0.03
0
-1000 0 1000
3.6e-05 0.16

MPP1
0.04
0.02
0
-1000 0 1000
3e-05 0.16

PHKA1
0.04
0.02
0
-1000 0 1000
1.3e-05 0.13

CCDC159
0.06
0.03
0
-1000 0 1000
5.6e-06 0.11

ENSG00000283913
0.04
0.02
0
-1000 0 1000
9.5e-07 0.092

TVP23C
0.04
0.02
0
-1000 0 1000
7.1e-06 0.095

ERO1B
0.04
0.02
0
-1000 0 1000
4.2e-06 0.12

SGSH
0.06
0.03
0
-1000 0 1000
0.00012 0.17

ZNF831
0.04
0.02
0
-1000 0 1000
2.4e-06 0.12

CTU1
0.04
0.02
0
-1000 0 1000
4.1e-06 0.073

CYP19A1
0.04
0.02
0
-1000 0 1000
2.1e-06 0.055

MST1P2
0.05
0.025
0
-1000 0 1000
5.2e-05 0.17

OSMR
0.04
0.02
0
-1000 0 1000
3.6e-06 0.094

COPS8-DT
0.04
0.02
0
-1000 0 1000
3.8e-06 0.13

SCIMP
0.04
0.02
0
-1000 0 1000
1.8e-06 0.11

TRAM2-AS1
0.04
0.02
0
-1000 0 1000
3.2e-05 0.14

AZU1
0.06
0.03
0
-1000 0 1000
7.2e-06 0.17

ENSG00000257759
0.04
0.02
0
-1000 0 1000
1.2e-06 0.089

MACORIS
0.04
0.02
0
-1000 0 1000
9.1e-07 0.15

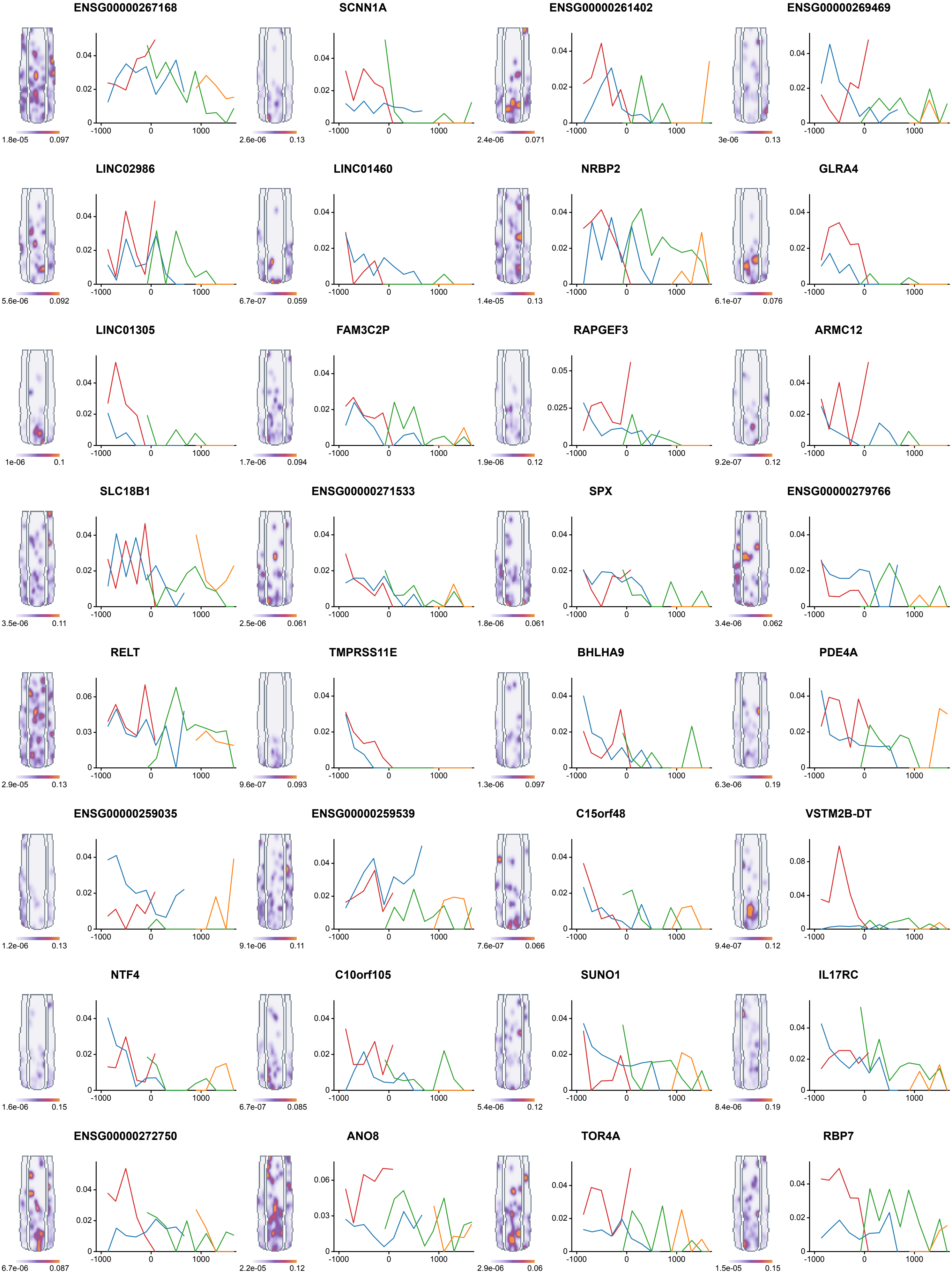

ENSG00000267168
0.04
0.02
0
-1000 0 1000
1.8e-05 0.097
SCNN1A
0.04
0.02
0
-1000 0 1000
2.6e-06 0.13
ENSG00000261402
0.04
0.02
0
-1000 0 1000
2.4e-06 0.071
ENSG00000269469
0.04
0.02
0
-1000 0 1000
3e-06 0.13
LINC02986
0.04
0.02
0
-1000 0 1000
5.6e-06 0.092
LINC01460
0.04
0.02
0
-1000 0 1000
6.7e-07 0.059
NRBP2
0.04
0.02
0
-1000 0 1000
1.4e-05 0.13
GLRA4
0.04
0.02
0
-1000 0 1000
6.1e-07 0.076
LINC01305
0.04
0.02
0
-1000 0 1000
1e-06 0.1
FAM3C2P
0.04
0.02
0
-1000 0 1000
1.7e-06 0.094
RAPGEF3
0.05
0.025
0
-1000 0 1000
1.9e-06 0.12
ARMC12
0.04
0.02
0
-1000 0 1000
9.2e-07 0.12
SLC18B1
0.04
0.02
0
-1000 0 1000
3.5e-06 0.11
ENSG00000271533
0.04
0.02
0
-1000 0 1000
2.5e-06 0.061
SPX
0.04
0.02
0
-1000 0 1000
1.8e-06 0.061
ENSG00000279766
0.04
0.02
0
-1000 0 1000
3.4e-06 0.062
RELT
0.06
0.03
0
-1000 0 1000
2.9e-05 0.13
TMPRSS11E
0.04
0.02
0
-1000 0 1000
9.6e-07 0.093
BHLHA9
0.04
0.02
0
-1000 0 1000
1.3e-06 0.097
PDE4A
0.04
0.02
0
-1000 0 1000
6.3e-06 0.19
ENSG00000259035
0.04
0.02
0
-1000 0 1000
1.2e-06 0.13
ENSG00000259539
0.04
0.02
0
-1000 0 1000
9.1e-06 0.11
C15orf48
0.04
0.02
0
-1000 0 1000
7.6e-07 0.066
VSTM2B-DT
0.08
0.04
0
-1000 0 1000
9.4e-07 0.12
NTF4
0.04
0.02
0
-1000 0 1000
1.6e-06 0.15
C10orf105
0.04
0.02
0
-1000 0 1000
6.7e-07 0.085
SUNO1
0.04
0.02
0
-1000 0 1000
5.4e-06 0.12
IL17RC
0.04
0.02
0
-1000 0 1000
8.4e-06 0.19
ENSG00000272750
0.04
0.02
0
-1000 0 1000
6.7e-06 0.087
ANO8
0.06
0.03
0
-1000 0 1000
2.2e-05 0.12
TOR4A
0.04
0.02
0
-1000 0 1000
2.9e-06 0.06
RBP7
0.04
0.02
0
-1000 0 1000
1.5e-05 0.15

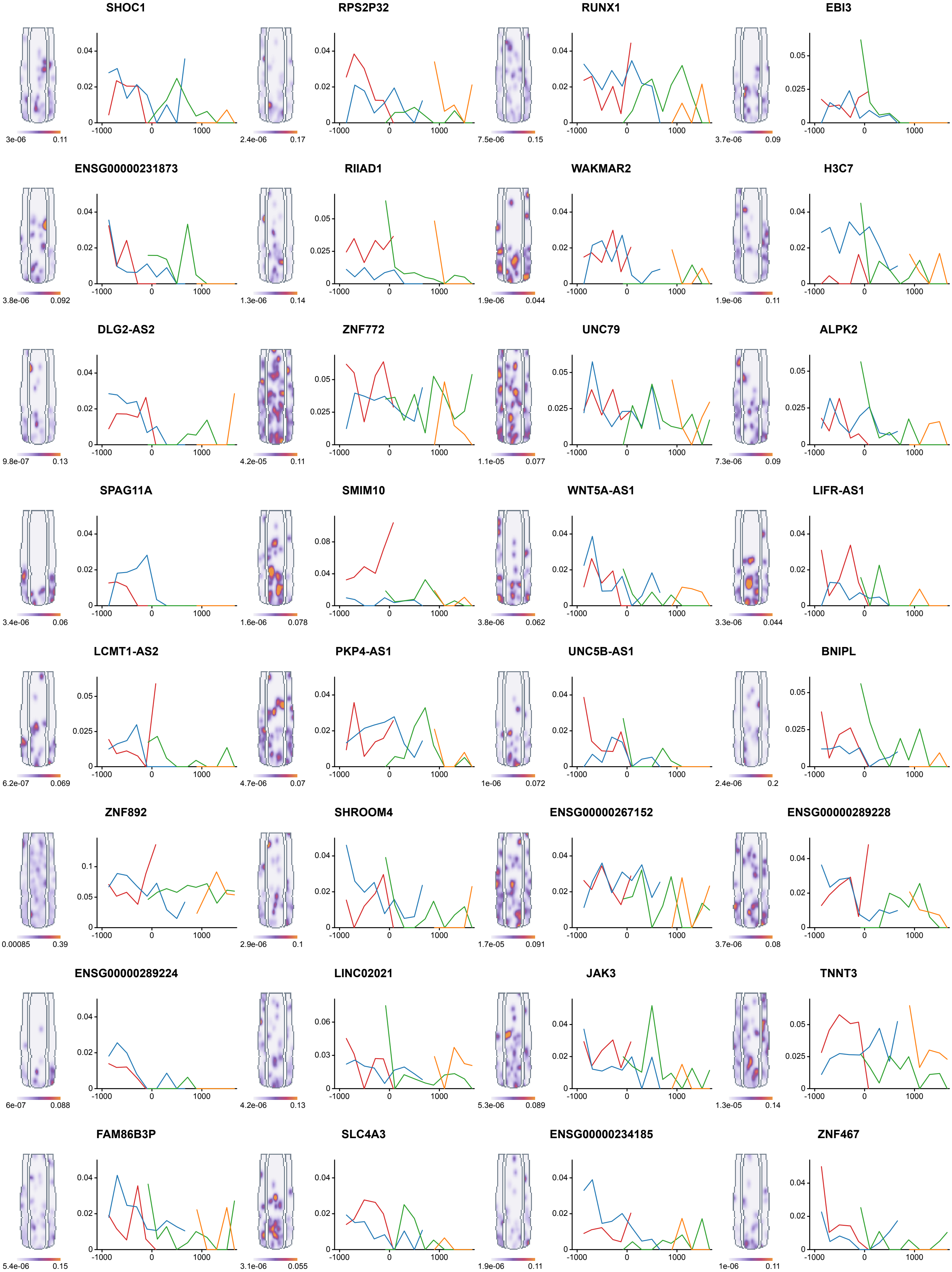

SHOC1
0.04
0.02
0
-1000 0 1000
3e-06 0.11
RPS2P32
0.04
0.02
0
-1000 0 1000
2.4e-06 0.17
RUNX1
0.04
0.02
0
-1000 0 1000
7.5e-06 0.15
EBI3
0.05
0.025
0
-1000 0 1000
3.7e-06 0.09
ENSG00000231873
0.04
0.02
0
-1000 0 1000
3.8e-06 0.092
RIIAD1
0.05
0.025
0
-1000 0 1000
1.3e-06 0.14
WAKMAR2
0.04
0.02
0
-1000 0 1000
1.9e-06 0.044
H3C7
0.04
0.02
0
-1000 0 1000
1.9e-06 0.11
DLG2-AS2
0.04
0.02
0
-1000 0 1000
9.8e-07 0.13
ZNF772
0.05
0.025
0
-1000 0 1000
4.2e-05 0.11
UNC79
0.05
0.025
0
-1000 0 1000
1.1e-05 0.077
ALPK2
0.05
0.025
0
-1000 0 1000
7.3e-06 0.09
SPAG11A
0.04
0.02
0
-1000 0 1000
3.4e-06 0.06
SMIM10
0.08
0.04
0
-1000 0 1000
1.6e-06 0.078
WNT5A-AS1
0.04
0.02
0
-1000 0 1000
3.8e-06 0.062
LIFR-AS1
0.04
0.02
0
-1000 0 1000
3.3e-06 0.044
LCMT1-AS2
0.05
0.025
0
-1000 0 1000
6.2e-07 0.069
PKP4-AS1
0.04
0.02
0
-1000 0 1000
4.7e-06 0.07
UNC5B-AS1
0.04
0.02
0
-1000 0 1000
1e-06 0.072
BNIPL
0.05
0.025
0
-1000 0 1000
2.4e-06 0.2
ZNF892
0.1
0.05
0
-1000 0 1000
0.00085 0.39
SHROOM4
0.04
0.02
0
-1000 0 1000
2.9e-06 0.1
ENSG00000267152
0.04
0.02
0
-1000 0 1000
1.7e-05 0.091
ENSG00000289228
0.04
0.02
0
-1000 0 1000
3.7e-06 0.08
ENSG00000289224
0.04
0.02
0
-1000 0 1000
6e-07 0.088
LINC02021
0.06
0.03
0
-1000 0 1000
4.2e-06 0.13
JAK3
0.04
0.02
0
-1000 0 1000
5.3e-06 0.089
TNNT3
0.05
0.025
0
-1000 0 1000
1.3e-05 0.14
FAM86B3P
0.04
0.02
0
-1000 0 1000
5.4e-06 0.15
SLC4A3
0.04
0.02
0
-1000 0 1000
3.1e-06 0.055
ENSG00000234185
0.04
0.02
0
-1000 0 1000
1.9e-06 0.11
ZNF467
0.04
0.02
0
-1000 0 1000
1e-06 0.11

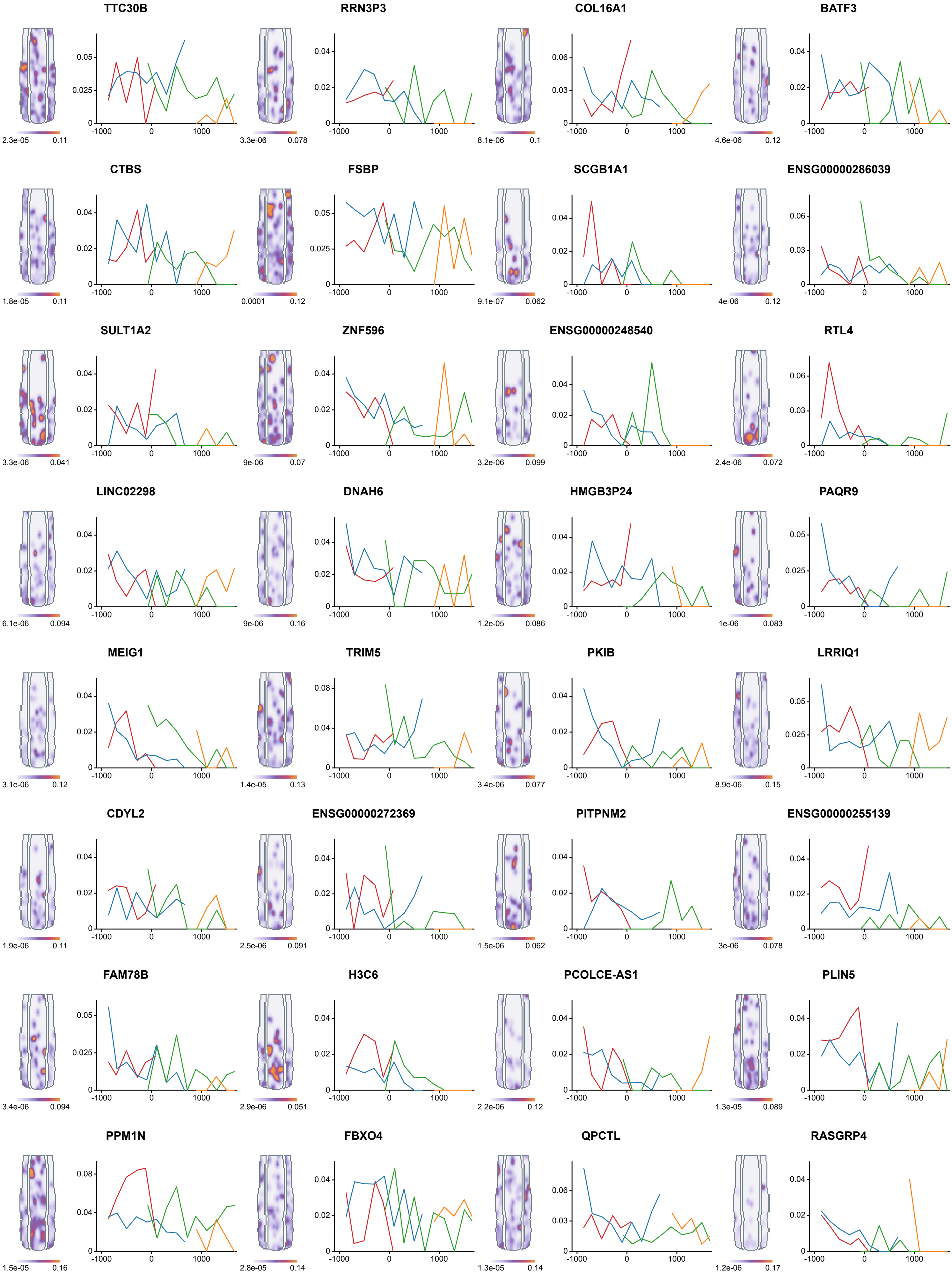

TTC30B
0.05 0.025 0
-1000 0 1000
2.3e-05 0.11
RRN3P3
0.04 0.02 0
-1000 0 1000
3.3e-06 0.078
COL16A1
0.06 0.03 0
-1000 0 1000
8.1e-06 0.1
BATF3
0.04 0.02 0
-1000 0 1000
4.6e-06 0.12
CTBS
0.04 0.02 0
-1000 0 1000
1.8e-05 0.11
FSBP
0.05 0.025 0
-1000 0 1000
0.0001 0.12
SCGB1A1
0.04 0.02 0
-1000 0 1000
9.1e-07 0.062
ENSG00000286039
0.06 0.03 0
-1000 0 1000
4e-06 0.12
SULT1A2
0.04 0.02 0
-1000 0 1000
3.3e-06 0.041
ZNF596
0.04 0.02 0
-1000 0 1000
9e-06 0.07
ENSG00000248540
0.04 0.02 0
-1000 0 1000
3.2e-06 0.099
RTL4
0.06 0.03 0
-1000 0 1000
2.4e-06 0.072
LINC02298
0.04 0.02 0
-1000 0 1000
6.1e-06 0.094
DNAH6
0.04 0.02 0
-1000 0 1000
9e-06 0.16
HMGB3P24
0.04 0.02 0
-1000 0 1000
1.2e-05 0.086
PAQR9
0.05 0.025 0
-1000 0 1000
1e-06 0.083
MEIG1
0.04 0.02 0
-1000 0 1000
3.1e-06 0.12
TRIM5
0.08 0.04 0
-1000 0 1000
1.4e-05 0.13
PKIB
0.04 0.02 0
-1000 0 1000
3.4e-06 0.077
LRRIQ1
0.05 0.025 0
-1000 0 1000
8.9e-06 0.15
CDYL2
0.04 0.02 0
-1000 0 1000
1.9e-06 0.11
ENSG00000272369
0.04 0.02 0
-1000 0 1000
2.5e-06 0.091
PITPNM2
0.04 0.02 0
-1000 0 1000
1.5e-06 0.062
ENSG00000255139
0.04 0.02 0
-1000 0 1000
3e-06 0.078
FAM78B
0.05 0.025 0
-1000 0 1000
3.4e-06 0.094
H3C6
0.04 0.02 0
-1000 0 1000
2.9e-06 0.051
PCOLCE-AS1
0.04 0.02 0
-1000 0 1000
2.2e-06 0.12
PLIN5
0.04 0.02 0
-1000 0 1000
1.3e-05 0.089
PPM1N
0.08 0.04 0
-1000 0 1000
1.5e-05 0.16
FBXO4
0.04 0.02 0
-1000 0 1000
2.8e-05 0.14
QPCTL
0.06 0.03 0
-1000 0 1000
1.3e-05 0.14
RASGRP4
0.04 0.02 0
-1000 0 1000
1.2e-06 0.17

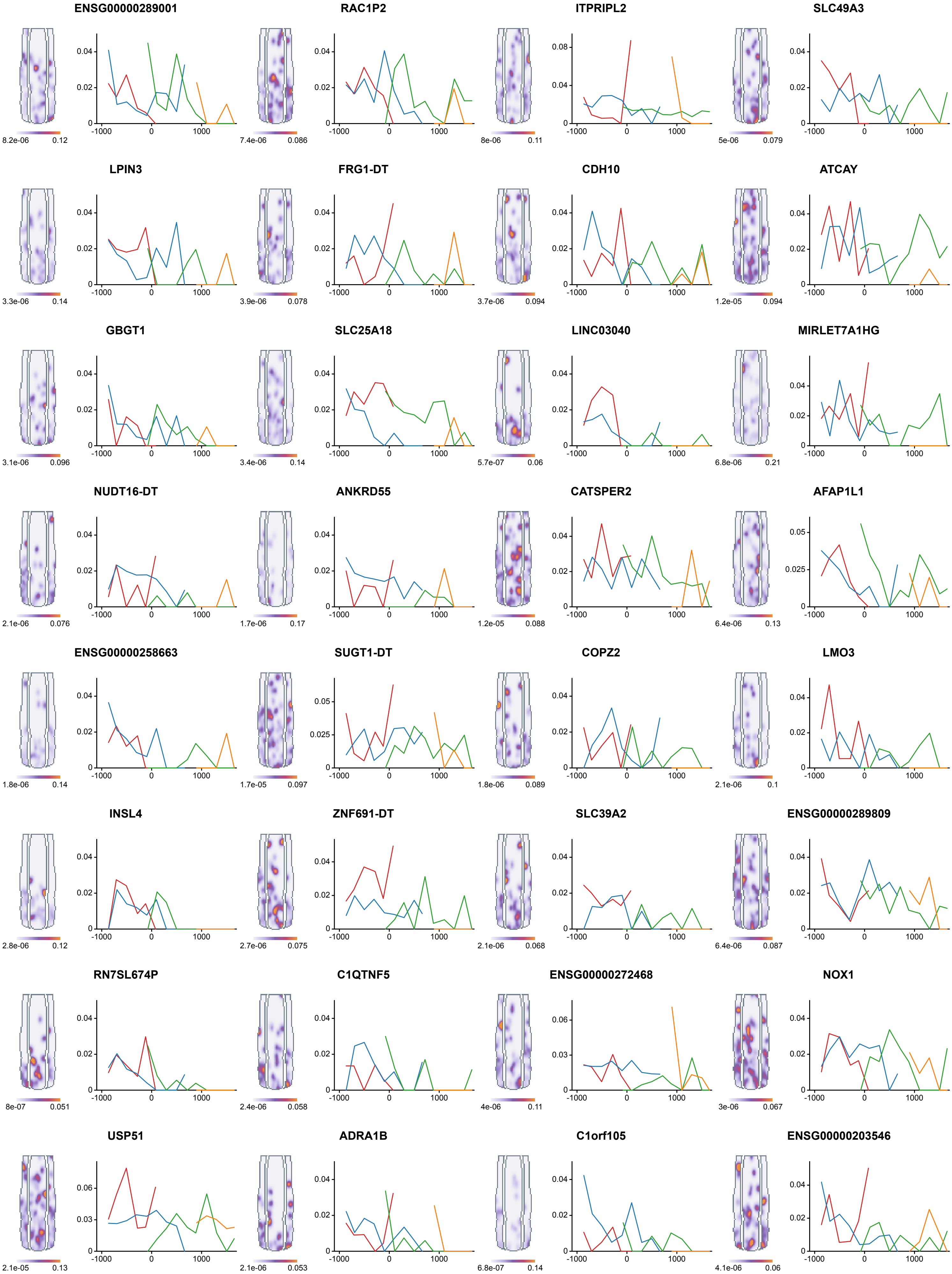

ENSG00000289001
0.04
0.02
0
-1000 0 1000
8.2e-06 0.12

RAC1P2
0.04
0.02
0
-1000 0 1000
7.4e-06 0.086

ITPRIPL2
0.08
0.04
0
-1000 0 1000
8e-06 0.11

SLC49A3
0.04
0.02
0
-1000 0 1000
5e-06 0.079

LPIN3
0.04
0.02
0
-1000 0 1000
3.3e-06 0.14

FRG1-DT
0.04
0.02
0
-1000 0 1000
3.9e-06 0.078

CDH10
0.04
0.02
0
-1000 0 1000
3.7e-06 0.094

ATCAY
0.04
0.02
0
-1000 0 1000
1.2e-05 0.094

GBGT1
0.04
0.02
0
-1000 0 1000
3.1e-06 0.096

SLC25A18
0.04
0.02
0
-1000 0 1000
3.4e-06 0.14

LINC03040
0.04
0.02
0
-1000 0 1000
5.7e-07 0.06

MIRLET7A1HG
0.04
0.02
0
-1000 0 1000
6.8e-06 0.21

NUDT16-DT
0.04
0.02
0
-1000 0 1000
2.1e-06 0.076

ANKRD55
0.04
0.02
0
-1000 0 1000
1.7e-06 0.17

CATSPER2
0.04
0.02
0
-1000 0 1000
1.2e-05 0.088

AFAP1L1
0.05
0.025
0
-1000 0 1000
6.4e-06 0.13

ENSG00000258663
0.04
0.02
0
-1000 0 1000
1.8e-06 0.14

SUGT1-DT
0.05
0.025
0
-1000 0 1000
1.7e-05 0.097

COPZ2
0.04
0.02
0
-1000 0 1000
1.8e-06 0.089

LMO3
0.04
0.02
0
-1000 0 1000
2.1e-06 0.1

INSL4
0.04
0.02
0
-1000 0 1000
2.8e-06 0.12

ZNF691-DT
0.04
0.02
0
-1000 0 1000
2.7e-06 0.075

SLC39A2
0.04
0.02
0
-1000 0 1000
2.1e-06 0.068

ENSG00000289809
0.04
0.02
0
-1000 0 1000
6.4e-06 0.087

RN7SL674P
0.04
0.02
0
-1000 0 1000
8e-07 0.051

C1QTNF5
0.04
0.02
0
-1000 0 1000
2.4e-06 0.058

ENSG00000272468
0.06
0.03
0
-1000 0 1000
4e-06 0.11

NOX1
0.04
0.02
0
-1000 0 1000
3e-06 0.067

USP51
0.06
0.03
0
-1000 0 1000
2.1e-05 0.13

ADRA1B
0.04
0.02
0
-1000 0 1000
2.1e-06 0.053

C1orf105
0.04
0.02
0
-1000 0 1000
6.8e-07 0.14

ENSG00000203546
0.04
0.02
0
-1000 0 1000
4.1e-06 0.06

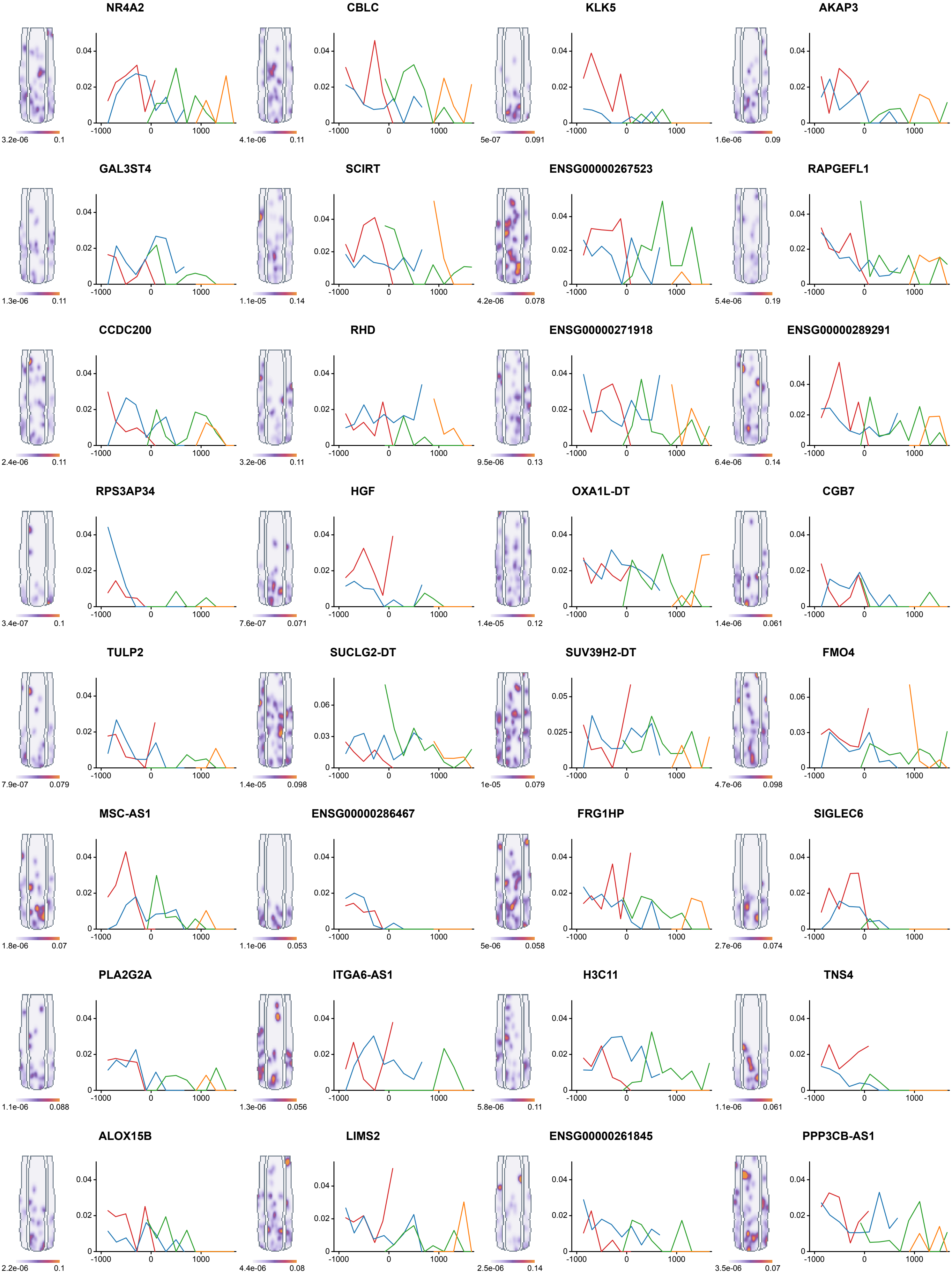

NR4A2
0.04
0.02
0
-1000 0 1000
3.2e-06 0.1
CBLC
0.04
0.02
0
-1000 0 1000
4.1e-06 0.11
KLK5
0.04
0.02
0
-1000 0 1000
5e-07 0.091
AKAP3
0.04
0.02
0
-1000 0 1000
1.6e-06 0.09
GAL3ST4
0.04
0.02
0
-1000 0 1000
1.3e-06 0.11
SCIRT
0.04
0.02
0
-1000 0 1000
1.1e-05 0.14
ENSG00000267523
0.04
0.02
0
-1000 0 1000
4.2e-06 0.078
RAPGEFL1
0.04
0.02
0
-1000 0 1000
5.4e-06 0.19
CCDC200
0.04
0.02
0
-1000 0 1000
2.4e-06 0.11
RHD
0.04
0.02
0
-1000 0 1000
3.2e-06 0.11
ENSG00000271918
0.04
0.02
0
-1000 0 1000
9.5e-06 0.13
ENSG00000289291
0.04
0.02
0
-1000 0 1000
6.4e-06 0.14
RPS3AP34
0.04
0.02
0
-1000 0 1000
3.4e-07 0.1
HGF
0.04
0.02
0
-1000 0 1000
7.6e-07 0.071
OXA1L-DT
0.04
0.02
0
-1000 0 1000
1.4e-05 0.12
CGB7
0.04
0.02
0
-1000 0 1000
1.4e-06 0.061
TULP2
0.04
0.02
0
-1000 0 1000
7.9e-07 0.079
SUCLG2-DT
0.06
0.03
0
-1000 0 1000
1.4e-05 0.098
SUV39H2-DT
0.05
0.025
0
-1000 0 1000
1e-05 0.079
FMO4
0.06
0.03
0
-1000 0 1000
4.7e-06 0.098
MSC-AS1
0.04
0.02
0
-1000 0 1000
1.8e-06 0.07
ENSG00000286467
0.04
0.02
0
-1000 0 1000
1.1e-06 0.053
FRG1HP
0.04
0.02
0
-1000 0 1000
5e-06 0.058
SIGLEC6
0.04
0.02
0
-1000 0 1000
2.7e-06 0.074
PLA2G2A
0.04
0.02
0
-1000 0 1000
1.1e-06 0.088
ITGA6-AS1
0.04
0.02
0
-1000 0 1000
1.3e-06 0.056
H3C11
0.04
0.02
0
-1000 0 1000
5.8e-06 0.11
TNS4
0.04
0.02
0
-1000 0 1000
1.1e-06 0.061
ALOX15B
0.04
0.02
0
-1000 0 1000
2.2e-06 0.1
LIMS2
0.04
0.02
0
-1000 0 1000
4.4e-06 0.08
ENSG00000261845
0.04
0.02
0
-1000 0 1000
2.5e-06 0.14
PPP3CB-AS1
0.04
0.02
0
-1000 0 1000
3.5e-06 0.07

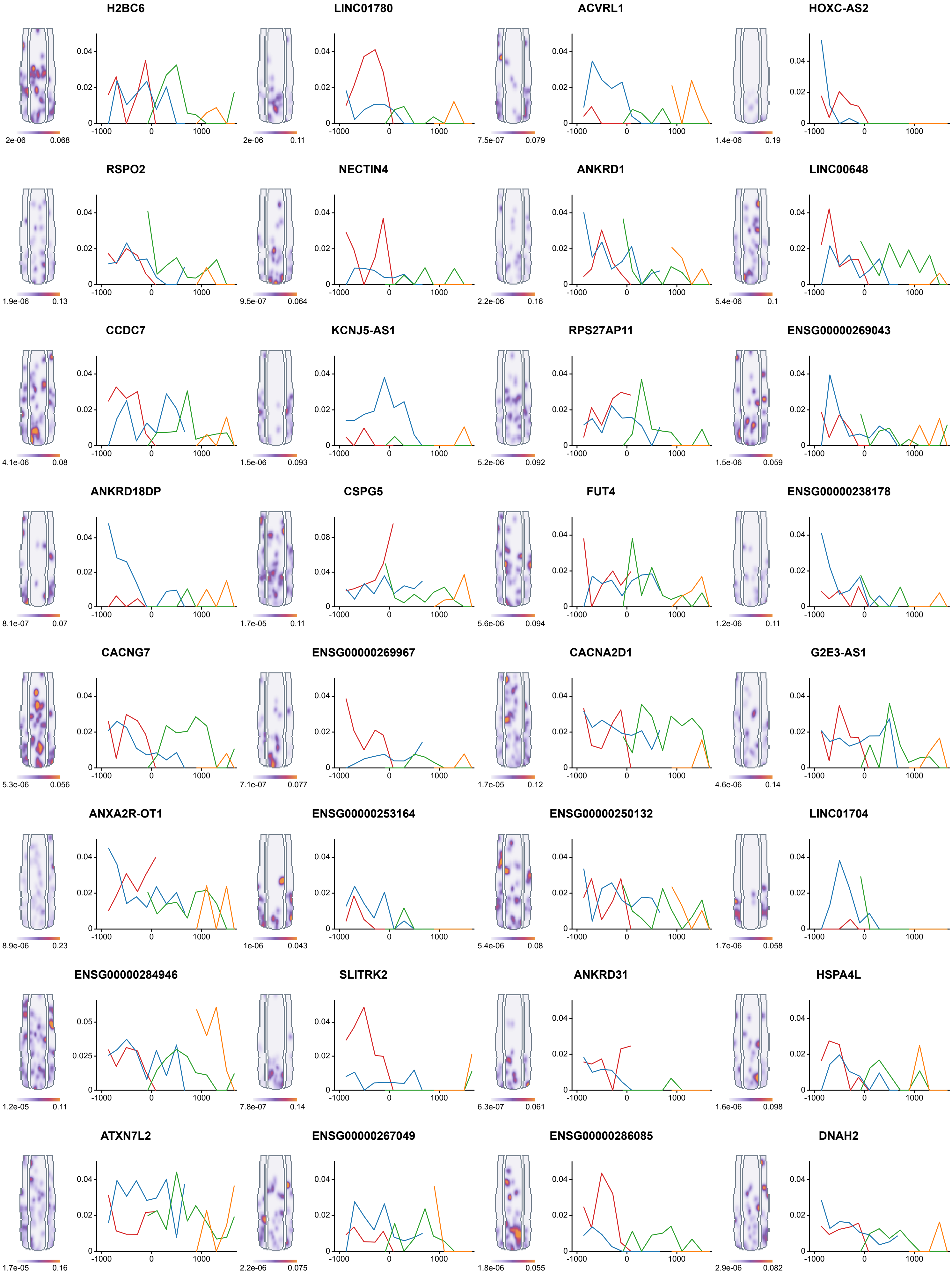

H2BC6
0.04
0.02
0
-1000 0 1000
2e-06 0.068
LINC01780
0.04
0.02
0
-1000 0 1000
2e-06 0.11
ACVRL1
0.04
0.02
0
-1000 0 1000
7.5e-07 0.079
HOXC-AS2
0.04
0.02
0
-1000 0 1000
1.4e-06 0.19
RSPO2
0.04
0.02
0
-1000 0 1000
1.9e-06 0.13
NECTIN4
0.04
0.02
0
-1000 0 1000
9.5e-07 0.064
ANKRD1
0.04
0.02
0
-1000 0 1000
2.2e-06 0.16
LINC00648
0.04
0.02
0
-1000 0 1000
5.4e-06 0.1
CCDC7
0.04
0.02
0
-1000 0 1000
4.1e-06 0.08
KCNJ5-AS1
0.04
0.02
0
-1000 0 1000
1.5e-06 0.093
RPS27AP11
0.04
0.02
0
-1000 0 1000
5.2e-06 0.092
ENSG00000269043
0.04
0.02
0
-1000 0 1000
1.5e-06 0.059
ANKRD18DP
0.04
0.02
0
-1000 0 1000
8.1e-07 0.07
CSPG5
0.08
0.04
0
-1000 0 1000
1.7e-05 0.11
FUT4
0.04
0.02
0
-1000 0 1000
5.6e-06 0.094
ENSG00000238178
0.04
0.02
0
-1000 0 1000
1.2e-06 0.11
CACNG7
0.04
0.02
0
-1000 0 1000
5.3e-06 0.056
ENSG00000269967
0.04
0.02
0
-1000 0 1000
7.1e-07 0.077
CACNA2D1
0.04
0.02
0
-1000 0 1000
1.7e-05 0.12
G2E3-AS1
0.04
0.02
0
-1000 0 1000
4.6e-06 0.14
ANXA2R-OT1
0.04
0.02
0
-1000 0 1000
8.9e-06 0.23
ENSG00000253164
0.04
0.02
0
-1000 0 1000
1e-06 0.043
ENSG00000250132
0.04
0.02
0
-1000 0 1000
5.4e-06 0.08
LINC01704
0.04
0.02
0
-1000 0 1000
1.7e-06 0.058
ENSG00000284946
0.05
0.025
0
-1000 0 1000
1.2e-05 0.11
SLITRK2
0.04
0.02
0
-1000 0 1000
7.8e-07 0.14
ANKRD31
0.04
0.02
0
-1000 0 1000
6.3e-07 0.061
HSPA4L
0.04
0.02
0
-1000 0 1000
1.6e-06 0.098
ATXN7L2
0.04
0.02
0
-1000 0 1000
1.7e-05 0.16
ENSG00000267049
0.04
0.02
0
-1000 0 1000
2.2e-06 0.075
ENSG00000286085
0.04
0.02
0
-1000 0 1000
1.8e-06 0.055
DNAH2
0.04
0.02
0
-1000 0 1000
2.9e-06 0.082

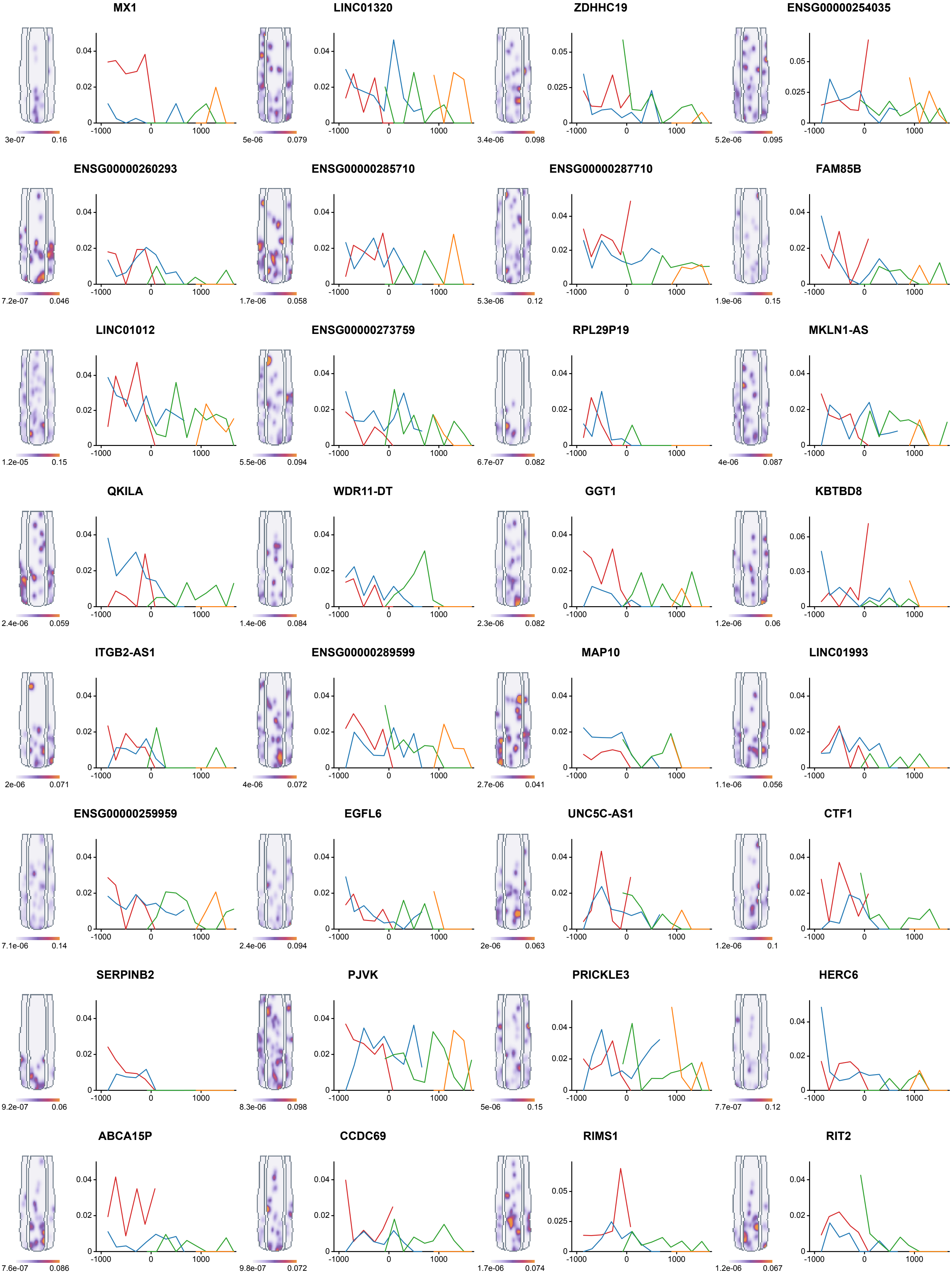

MX1
0.04
0.02
0
-1000 0 1000
3e-07 0.16

LINC01320
0.04
0.02
0
-1000 0 1000
5e-06 0.079

ZDHHC19
0.05
0.025
0
-1000 0 1000
3.4e-06 0.098

ENSG00000254035
0.05
0.025
0
-1000 0 1000
5.2e-06 0.095

ENSG00000260293
0.04
0.02
0
-1000 0 1000
7.2e-07 0.046

ENSG00000285710
0.04
0.02
0
-1000 0 1000
1.7e-06 0.058

ENSG00000287710
0.04
0.02
0
-1000 0 1000
5.3e-06 0.12

FAM85B
0.04
0.02
0
-1000 0 1000
1.9e-06 0.15

LINC01012
0.04
0.02
0
-1000 0 1000
1.2e-05 0.15

ENSG00000273759
0.04
0.02
0
-1000 0 1000
5.5e-06 0.094

RPL29P19
0.04
0.02
0
-1000 0 1000
6.7e-07 0.082

MKLN1-AS
0.04
0.02
0
-1000 0 1000
4e-06 0.087

QKILA
0.04
0.02
0
-1000 0 1000
2.4e-06 0.059

WDR11-DT
0.04
0.02
0
-1000 0 1000
1.4e-06 0.084

GGT1
0.04
0.02
0
-1000 0 1000
2.3e-06 0.082

KBTBD8
0.06
0.03
0
-1000 0 1000
1.2e-06 0.06

ITGB2-AS1
0.04
0.02
0
-1000 0 1000
2e-06 0.071

ENSG00000289599
0.04
0.02
0
-1000 0 1000
4e-06 0.072

MAP10
0.04
0.02
0
-1000 0 1000
2.7e-06 0.041

LINC01993
0.04
0.02
0
-1000 0 1000
1.1e-06 0.056

ENSG00000259959
0.04
0.02
0
-1000 0 1000
7.1e-06 0.14

EGFL6
0.04
0.02
0
-1000 0 1000
2.4e-06 0.094

UNC5C-AS1
0.04
0.02
0
-1000 0 1000
2e-06 0.063

CTF1
0.04
0.02
0
-1000 0 1000
1.2e-06 0.1

SERPINB2
0.04
0.02
0
-1000 0 1000
9.2e-07 0.06

PJVK
0.04
0.02
0
-1000 0 1000
8.3e-06 0.098

PRICKLE3
0.04
0.02
0
-1000 0 1000
5e-06 0.15

HERC6
0.04
0.02
0
-1000 0 1000
7.7e-07 0.12

ABCA15P
0.04
0.02
0
-1000 0 1000
7.6e-07 0.086

CCDC69
0.04
0.02
0
-1000 0 1000
9.8e-07 0.072

RIMS1
0.05
0.025
0
-1000 0 1000
1.7e-06 0.074

RIT2
0.04
0.02
0
-1000 0 1000
1.2e-06 0.067

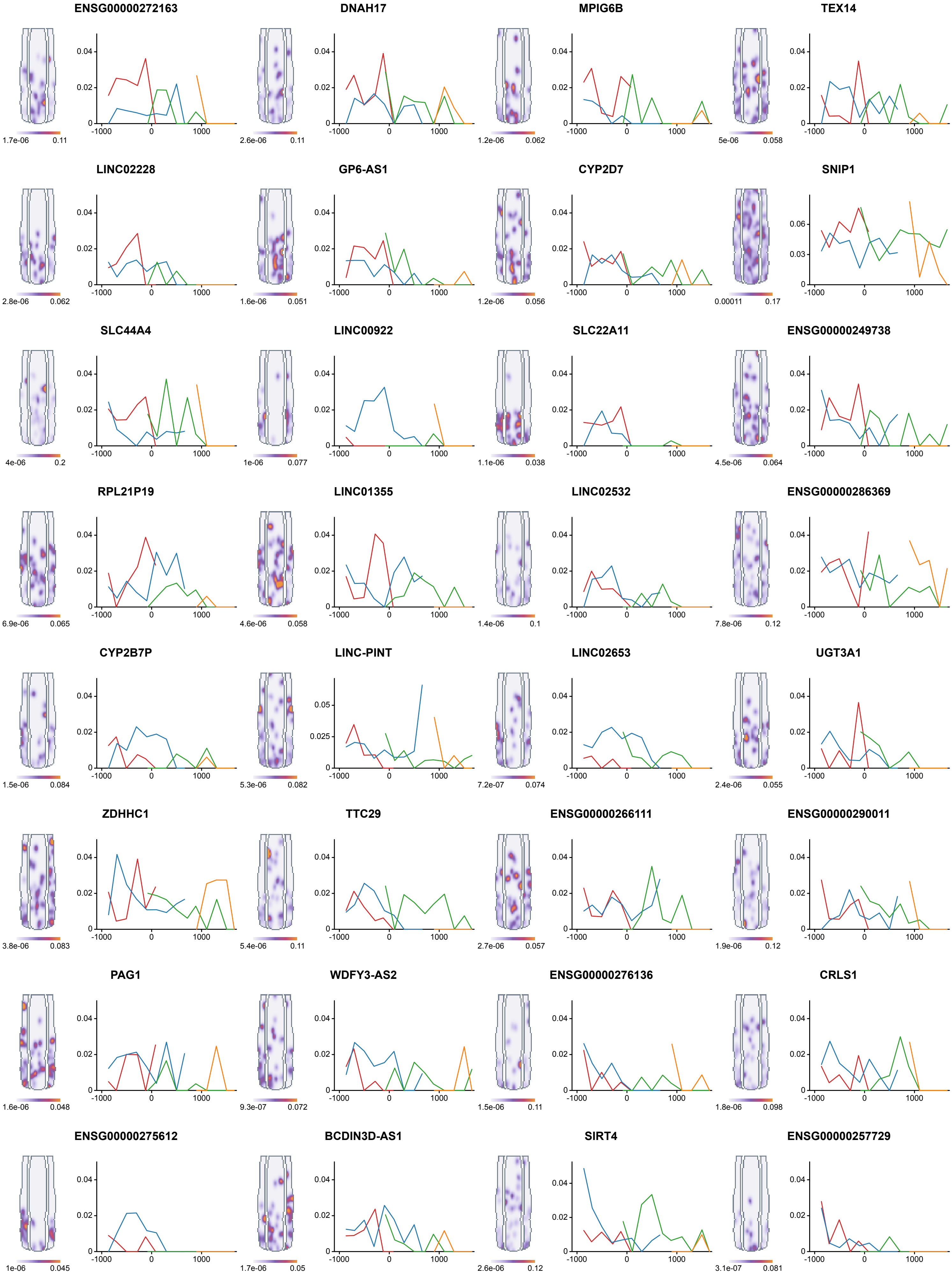

ENSG00000272163
0.04 0.02 0
-1000 0 1000
1.7e-06 0.11

DNAH17
0.04 0.02 0
-1000 0 1000
2.6e-06 0.11

MPIG6B
0.04 0.02 0
-1000 0 1000
1.2e-06 0.062

TEX14
0.04 0.02 0
-1000 0 1000
5e-06 0.058

LINC02228
0.04 0.02 0
-1000 0 1000
2.8e-06 0.062

GP6-AS1
0.04 0.02 0
-1000 0 1000
1.6e-06 0.051

CYP2D7
0.04 0.02 0
-1000 0 1000
1.2e-06 0.056

SNIP1
0.06 0.03 0
-1000 0 1000
0.00011 0.17

SLC44A4
0.04 0.02 0
-1000 0 1000
4e-06 0.2

LINC00922
0.04 0.02 0
-1000 0 1000
1e-06 0.077

SLC22A11
0.04 0.02 0
-1000 0 1000
1.1e-06 0.038

ENSG00000249738
0.04 0.02 0
-1000 0 1000
4.5e-06 0.064

RPL21P19
0.04 0.02 0
-1000 0 1000
6.9e-06 0.065

LINC01355
0.04 0.02 0
-1000 0 1000
4.6e-06 0.058

LINC02532
0.04 0.02 0
-1000 0 1000
1.4e-06 0.1

ENSG00000286369
0.04 0.02 0
-1000 0 1000
7.8e-06 0.12

CYP2B7P
0.04 0.02 0
-1000 0 1000
1.5e-06 0.084

LINC-PINT
0.05 0.025 0
-1000 0 1000
5.3e-06 0.082

LINC02653
0.04 0.02 0
-1000 0 1000
7.2e-07 0.074

UGT3A1
0.04 0.02 0
-1000 0 1000
2.4e-06 0.055

ZDHHC1
0.04 0.02 0
-1000 0 1000
3.8e-06 0.083

TTC29
0.04 0.02 0
-1000 0 1000
5.4e-06 0.11

ENSG00000266111
0.04 0.02 0
-1000 0 1000
2.7e-06 0.057

ENSG00000290011
0.04 0.02 0
-1000 0 1000
1.9e-06 0.12

PAG1
0.04 0.02 0
-1000 0 1000
1.6e-06 0.048

WDFY3-AS2
0.04 0.02 0
-1000 0 1000
9.3e-07 0.072

ENSG00000276136
0.04 0.02 0
-1000 0 1000
1.5e-06 0.11

CRLS1
0.04 0.02 0
-1000 0 1000
1.8e-06 0.098

ENSG00000275612
0.04 0.02 0
-1000 0 1000
1e-06 0.045

BCDIN3D-AS1
0.04 0.02 0
-1000 0 1000
1.7e-06 0.05

SIRT4
0.04 0.02 0
-1000 0 1000
2.6e-06 0.12

ENSG00000257729
0.04 0.02 0
-1000 0 1000
3.1e-07 0.081

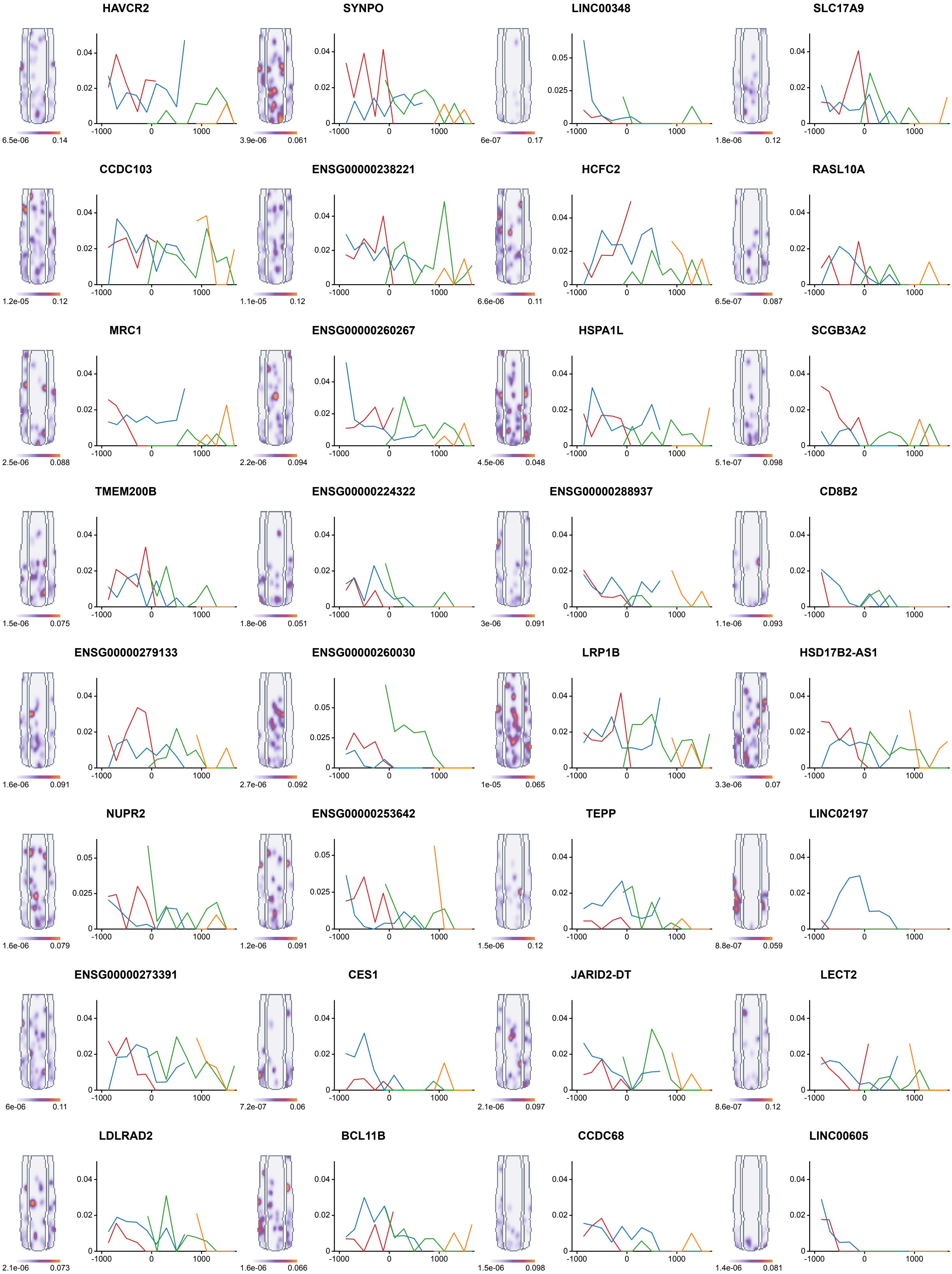

HAVCR2
0.04
0.02
0
-1000 0 1000
6.5e-06 0.14
SYNPO
0.04
0.02
0
-1000 0 1000
3.9e-06 0.061
LINC00348
0.05
0.025
0
-1000 0 1000
6e-07 0.17
SLC17A9
0.04
0.02
0
-1000 0 1000
1.8e-06 0.12
CCDC103
0.04
0.02
0
-1000 0 1000
1.2e-05 0.12
ENSG00000238221
0.04
0.02
0
-1000 0 1000
1.1e-05 0.12
HCFC2
0.04
0.02
0
-1000 0 1000
6.6e-06 0.11
RASL10A
0.04
0.02
0
-1000 0 1000
6.5e-07 0.087
MRC1
0.04
0.02
0
-1000 0 1000
2.5e-06 0.088
ENSG00000260267
0.04
0.02
0
-1000 0 1000
2.2e-06 0.094
HSPA1L
0.04
0.02
0
-1000 0 1000
4.5e-06 0.048
SCGB3A2
0.04
0.02
0
-1000 0 1000
5.1e-07 0.098
TMEM200B
0.04
0.02
0
-1000 0 1000
1.5e-06 0.075
ENSG00000224322
0.04
0.02
0
-1000 0 1000
1.8e-06 0.051
ENSG00000288937
0.04
0.02
0
-1000 0 1000
3e-06 0.091
CD8B2
0.04
0.02
0
-1000 0 1000
1.1e-06 0.093
ENSG00000279133
0.04
0.02
0
-1000 0 1000
1.6e-06 0.091
ENSG00000260030
0.05
0.025
0
-1000 0 1000
2.7e-06 0.092
LRP1B
0.04
0.02
0
-1000 0 1000
1e-05 0.065
HSD17B2-AS1
0.04
0.02
0
-1000 0 1000
3.3e-06 0.07
NUPR2
0.05
0.025
0
-1000 0 1000
1.6e-06 0.079
ENSG00000253642
0.05
0.025
0
-1000 0 1000
1.2e-06 0.091
TEPP
0.04
0.02
0
-1000 0 1000
1.5e-06 0.12
LINC02197
0.04
0.02
0
-1000 0 1000
8.8e-07 0.059
ENSG00000273391
0.04
0.02
0
-1000 0 1000
6e-06 0.11
CES1
0.04
0.02
0
-1000 0 1000
7.2e-07 0.06
JARID2-DT
0.04
0.02
0
-1000 0 1000
2.1e-06 0.097
LECT2
0.04
0.02
0
-1000 0 1000
8.6e-07 0.12
LDLRAD2
0.04
0.02
0
-1000 0 1000
2.1e-06 0.073
BCL11B
0.04
0.02
0
-1000 0 1000
1.6e-06 0.066
CCDC68
0.04
0.02
0
-1000 0 1000
1.5e-06 0.098
LINC00605
0.04
0.02
0
-1000 0 1000
1.4e-06 0.081

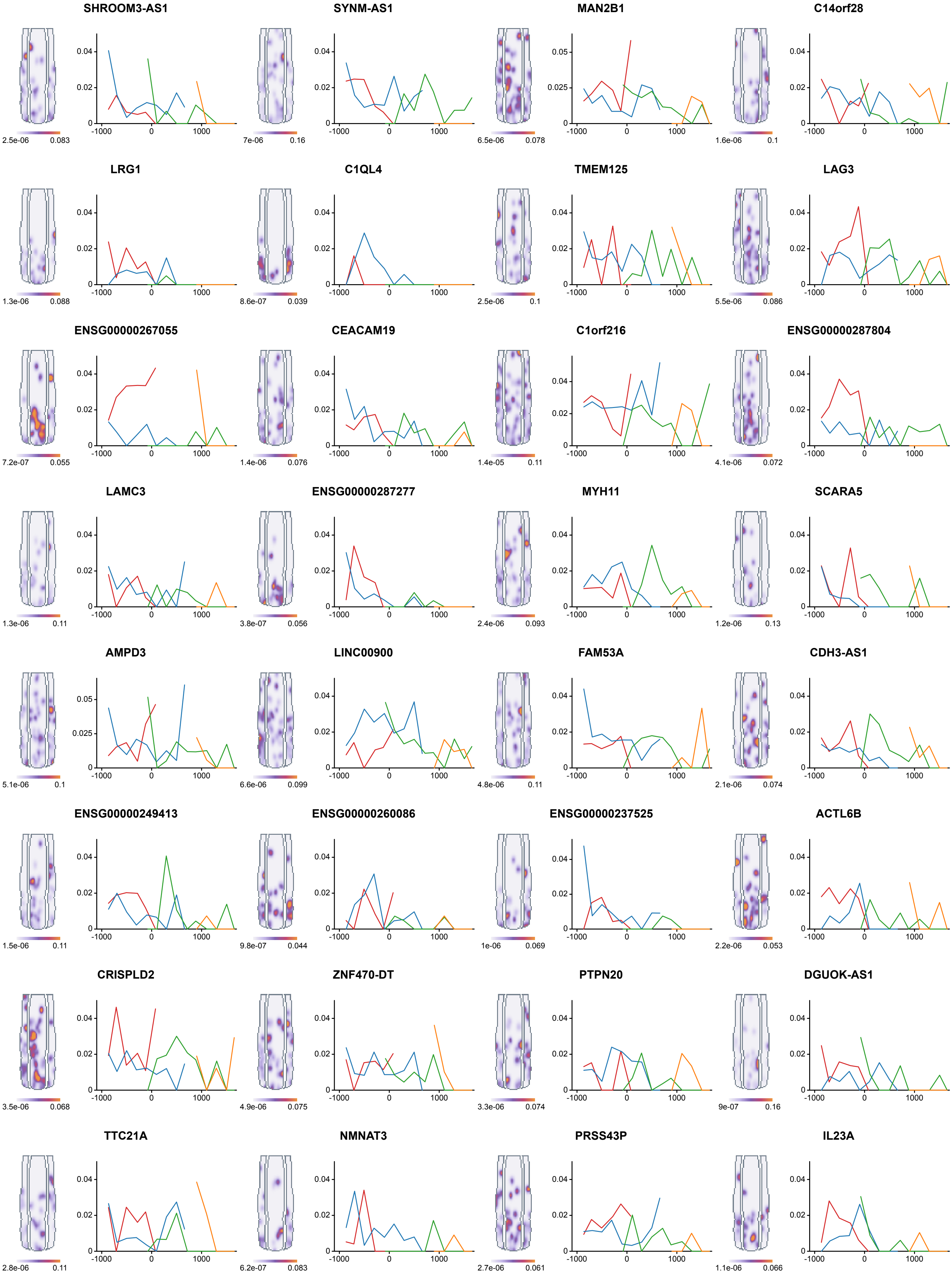

SHROOM3-AS1
0.04
0.02
0
-1000 0 1000
2.5e-06 0.083

SYNM-AS1
0.04
0.02
0
-1000 0 1000
7e-06 0.16

MAN2B1
0.05
0.025
0
-1000 0 1000
6.5e-06 0.078

C14orf28
0.04
0.02
0
-1000 0 1000
1.6e-06 0.1

LRG1
0.04
0.02
0
-1000 0 1000
1.3e-06 0.088

C1QL4
0.04
0.02
0
-1000 0 1000
8.6e-07 0.039

TMEM125
0.04
0.02
0
-1000 0 1000
2.5e-06 0.1

LAG3
0.04
0.02
0
-1000 0 1000
5.5e-06 0.086

ENSG00000267055
0.04
0.02
0
-1000 0 1000
7.2e-07 0.055

CEACAM19
0.04
0.02
0
-1000 0 1000
1.4e-06 0.076

C1orf216
0.04
0.02
0
-1000 0 1000
1.4e-05 0.11

ENSG00000287804
0.04
0.02
0
-1000 0 1000
4.1e-06 0.072

LAMC3
0.04
0.02
0
-1000 0 1000
1.3e-06 0.11

ENSG00000287277
0.04
0.02
0
-1000 0 1000
3.8e-07 0.056

MYH11
0.04
0.02
0
-1000 0 1000
2.4e-06 0.093

SCARA5
0.04
0.02
0
-1000 0 1000
1.2e-06 0.13

AMPD3
0.05
0.025
0
-1000 0 1000
5.1e-06 0.1

LINC00900
0.04
0.02
0
-1000 0 1000
6.6e-06 0.099

FAM53A
0.04
0.02
0
-1000 0 1000
4.8e-06 0.11

CDH3-AS1
0.04
0.02
0
-1000 0 1000
2.1e-06 0.074

ENSG00000249413
0.04
0.02
0
-1000 0 1000
1.5e-06 0.11

ENSG00000260086
0.04
0.02
0
-1000 0 1000
9.8e-07 0.044

ENSG00000237525
0.04
0.02
0
-1000 0 1000
1e-06 0.069

ACTL6B
0.04
0.02
0
-1000 0 1000
2.2e-06 0.053

CRISPLD2
0.04
0.02
0
-1000 0 1000
3.5e-06 0.068

ZNF470-DT
0.04
0.02
0
-1000 0 1000
4.9e-06 0.075

PTPN20
0.04
0.02
0
-1000 0 1000
3.3e-06 0.074

DGUOK-AS1
0.04
0.02
0
-1000 0 1000
9e-07 0.16

TTC21A
0.04
0.02
0
-1000 0 1000
2.8e-06 0.11

NMNAT3
0.04
0.02
0
-1000 0 1000
6.2e-07 0.083

PRSS43P
0.04
0.02
0
-1000 0 1000
2.7e-06 0.061

IL23A
0.04
0.02
0
-1000 0 1000
1.1e-06 0.066

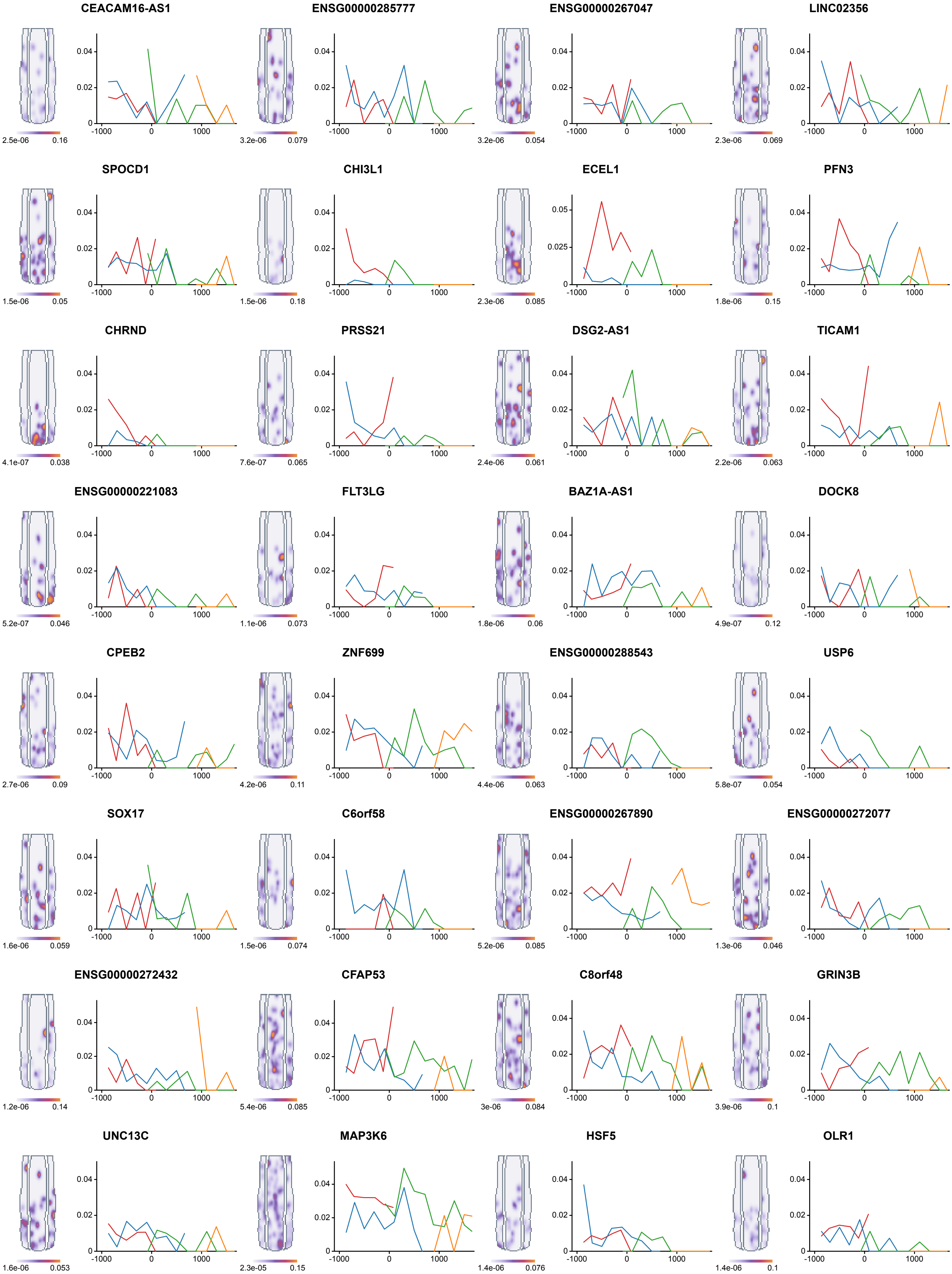

CEACAM16-AS1
0.04
0.02
0
-1000 0 1000
2.5e-06 0.16

ENSG00000285777
0.04
0.02
0
-1000 0 1000
3.2e-06 0.079

ENSG00000267047
0.04
0.02
0
-1000 0 1000
3.2e-06 0.054

LINC02356
0.04
0.02
0
-1000 0 1000
2.3e-06 0.069

SPOCD1
0.04
0.02
0
-1000 0 1000
1.5e-06 0.05

CHI3L1
0.04
0.02
0
-1000 0 1000
1.5e-06 0.18

ECEL1
0.05
0.025
0
-1000 0 1000
2.3e-06 0.085

PFN3
0.04
0.02
0
-1000 0 1000
1.8e-06 0.15

CHRND
0.04
0.02
0
-1000 0 1000
4.1e-07 0.038

PRSS21
0.04
0.02
0
-1000 0 1000
7.6e-07 0.065

DSG2-AS1
0.04
0.02
0
-1000 0 1000
2.4e-06 0.061

TICAM1
0.04
0.02
0
-1000 0 1000
2.2e-06 0.063

ENSG00000221083
0.04
0.02
0
-1000 0 1000
5.2e-07 0.046

FLT3LG
0.04
0.02
0
-1000 0 1000
1.1e-06 0.073

BAZ1A-AS1
0.04
0.02
0
-1000 0 1000
1.8e-06 0.06

DOCK8
0.04
0.02
0
-1000 0 1000
4.9e-07 0.12

CPEB2
0.04
0.02
0
-1000 0 1000
2.7e-06 0.09

ZNF699
0.04
0.02
0
-1000 0 1000
4.2e-06 0.11

ENSG00000288543
0.04
0.02
0
-1000 0 1000
4.4e-06 0.063

USP6
0.04
0.02
0
-1000 0 1000
5.8e-07 0.054

SOX17
0.04
0.02
0
-1000 0 1000
1.6e-06 0.059

C6orf58
0.04
0.02
0
-1000 0 1000
1.5e-06 0.074

ENSG00000267890
0.04
0.02
0
-1000 0 1000
5.2e-06 0.085

ENSG00000272077
0.04
0.02
0
-1000 0 1000
1.3e-06 0.046

ENSG00000272432
0.04
0.02
0
-1000 0 1000
1.2e-06 0.14

CFAP53
0.04
0.02
0
-1000 0 1000
5.4e-06 0.085

C8orf48
0.04
0.02
0
-1000 0 1000
3e-06 0.084

GRIN3B
0.04
0.02
0
-1000 0 1000
3.9e-06 0.1

UNC13C
0.04
0.02
0
-1000 0 1000
1.6e-06 0.053

MAP3K6
0.04
0.02
0
-1000 0 1000
2.3e-05 0.15

HSF5
0.04
0.02
0
-1000 0 1000
1.4e-06 0.076

OLR1
0.04
0.02
0
-1000 0 1000
1.4e-06 0.1

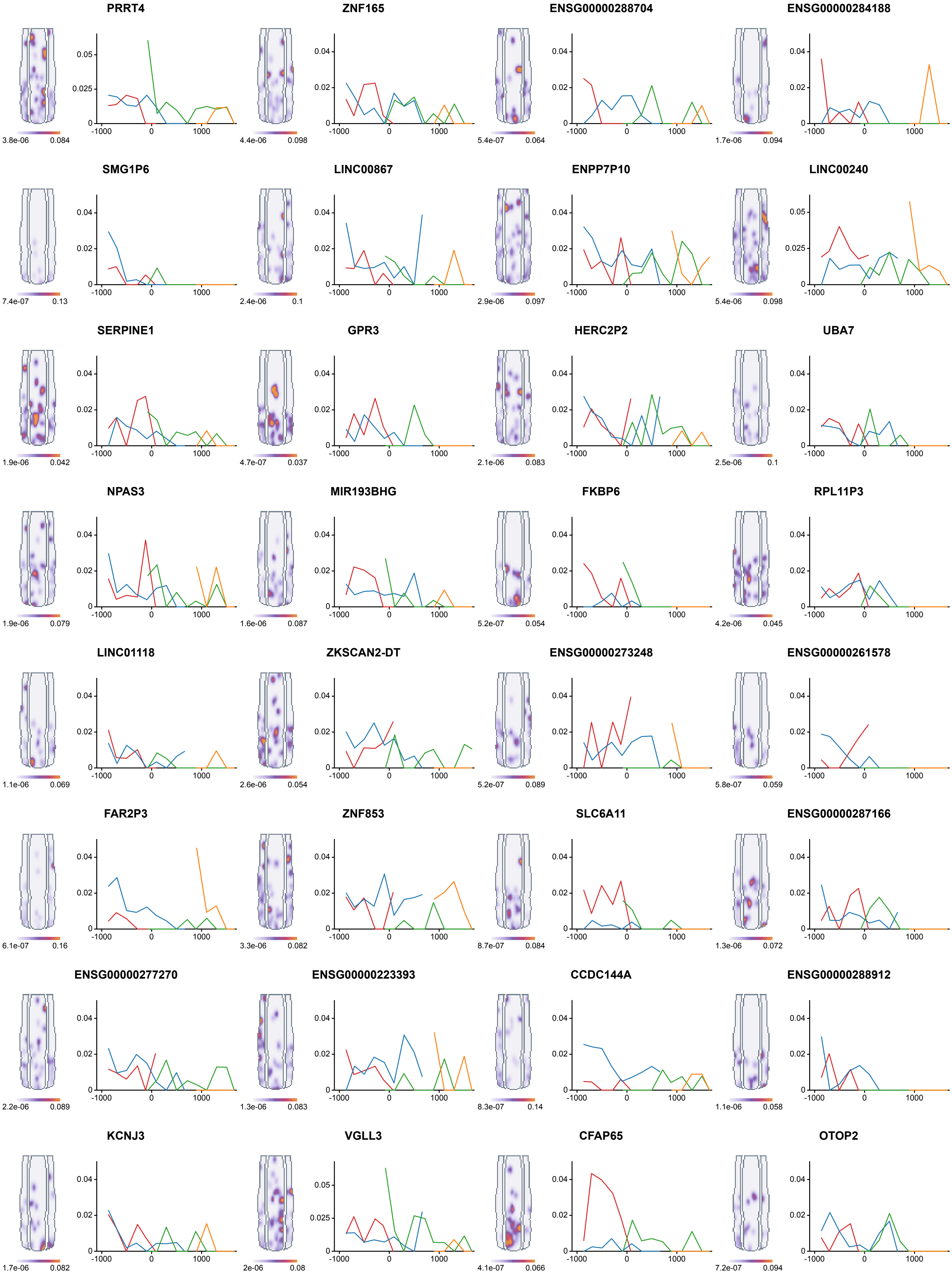

PRRT4
0.05
0.025
0
-1000 0 1000
3.8e-06 0.084
ZNF165
0.04
0.02
0
-1000 0 1000
4.4e-06 0.098
ENSG00000288704
0.04
0.02
0
-1000 0 1000
5.4e-07 0.064
ENSG00000284188
0.04
0.02
0
-1000 0 1000
1.7e-06 0.094
SMG1P6
0.04
0.02
0
-1000 0 1000
7.4e-07 0.13
LINC00867
0.04
0.02
0
-1000 0 1000
2.4e-06 0.1
ENPP7P10
0.04
0.02
0
-1000 0 1000
2.9e-06 0.097
LINC00240
0.05
0.025
0
-1000 0 1000
5.4e-06 0.098
SERPINE1
0.04
0.02
0
-1000 0 1000
1.9e-06 0.042
GPR3
0.04
0.02
0
-1000 0 1000
4.7e-07 0.037
HERC2P2
0.04
0.02
0
-1000 0 1000
2.1e-06 0.083
UBA7
0.04
0.02
0
-1000 0 1000
2.5e-06 0.1
NPAS3
0.04
0.02
0
-1000 0 1000
1.9e-06 0.079
MIR193BHG
0.04
0.02
0
-1000 0 1000
1.6e-06 0.087
FKBP6
0.04
0.02
0
-1000 0 1000
5.2e-07 0.054
RPL11P3
0.04
0.02
0
-1000 0 1000
4.2e-06 0.045
LINC01118
0.04
0.02
0
-1000 0 1000
1.1e-06 0.069
ZKSCAN2-DT
0.04
0.02
0
-1000 0 1000
2.6e-06 0.054
ENSG00000273248
0.04
0.02
0
-1000 0 1000
5.2e-07 0.089
ENSG00000261578
0.04
0.02
0
-1000 0 1000
5.8e-07 0.059
FAR2P3
0.04
0.02
0
-1000 0 1000
6.1e-07 0.16
ZNF853
0.04
0.02
0
-1000 0 1000
3.3e-06 0.082
SLC6A11
0.04
0.02
0
-1000 0 1000
8.7e-07 0.084
ENSG00000287166
0.04
0.02
0
-1000 0 1000
1.3e-06 0.072
ENSG00000277270
0.04
0.02
0
-1000 0 1000
2.2e-06 0.089
ENSG00000223393
0.04
0.02
0
-1000 0 1000
1.3e-06 0.083
CCDC144A
0.04
0.02
0
-1000 0 1000
8.3e-07 0.14
ENSG00000288912
0.04
0.02
0
-1000 0 1000
1.1e-06 0.058
KCNJ3
0.04
0.02
0
-1000 0 1000
1.7e-06 0.082
VGLL3
0.05
0.025
0
-1000 0 1000
2e-06 0.08
CFAP65
0.04
0.02
0
-1000 0 1000
4.1e-07 0.066
OTOP2
0.04
0.02
0
-1000 0 1000
7.2e-07 0.094

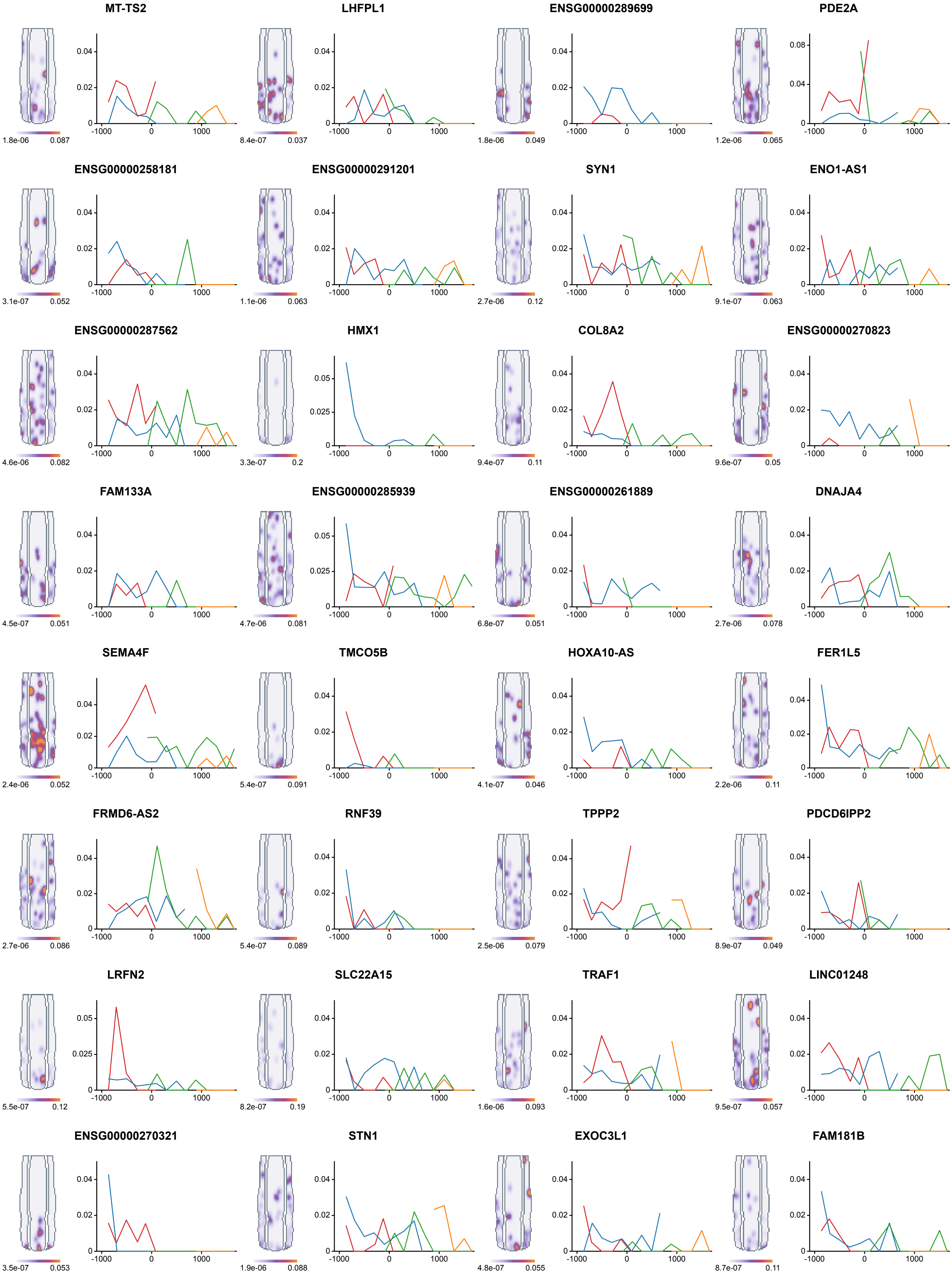

MT-TS2
0.04
0.02
0
-1000 0 1000
1.8e-06 0.087

LHFPL1
0.04
0.02
0
-1000 0 1000
8.4e-07 0.037

ENSG00000289699
0.04
0.02
0
-1000 0 1000
1.8e-06 0.049

PDE2A
0.08
0.04
0
-1000 0 1000
1.2e-06 0.065

ENSG00000258181
0.04
0.02
0
-1000 0 1000
3.1e-07 0.052

ENSG00000291201
0.04
0.02
0
-1000 0 1000
1.1e-06 0.063

SYN1
0.04
0.02
0
-1000 0 1000
2.7e-06 0.12

ENO1-AS1
0.04
0.02
0
-1000 0 1000
9.1e-07 0.063

ENSG00000287562
0.04
0.02
0
-1000 0 1000
4.6e-06 0.082

HMX1
0.05
0.025
0
-1000 0 1000
3.3e-07 0.2

COL8A2
0.04
0.02
0
-1000 0 1000
9.4e-07 0.11

ENSG00000270823
0.04
0.02
0
-1000 0 1000
9.6e-07 0.05

FAM133A
0.04
0.02
0
-1000 0 1000
4.5e-07 0.051

ENSG00000285939
0.05
0.025
0
-1000 0 1000
4.7e-06 0.081

ENSG00000261889
0.04
0.02
0
-1000 0 1000
6.8e-07 0.051

DNAJA4
0.04
0.02
0
-1000 0 1000
2.7e-06 0.078

SEMA4F
0.04
0.02
0
-1000 0 1000
2.4e-06 0.052

TMCO5B
0.04
0.02
0
-1000 0 1000
5.4e-07 0.091

HOXA10-AS
0.04
0.02
0
-1000 0 1000
4.1e-07 0.046

FER1L5
0.04
0.02
0
-1000 0 1000
2.2e-06 0.11

FRMD6-AS2
0.04
0.02
0
-1000 0 1000
2.7e-06 0.086

RNF39
0.04
0.02
0
-1000 0 1000
5.4e-07 0.089

TPPP2
0.04
0.02
0
-1000 0 1000
2.5e-06 0.079

PDCD6IPP2
0.04
0.02
0
-1000 0 1000
8.9e-07 0.049

LRFN2
0.05
0.025
0
-1000 0 1000
5.5e-07 0.12

SLC22A15
0.04
0.02
0
-1000 0 1000
8.2e-07 0.19

TRAF1
0.04
0.02
0
-1000 0 1000
1.6e-06 0.093

LINC01248
0.04
0.02
0
-1000 0 1000
9.5e-07 0.057

ENSG00000270321
0.04
0.02
0
-1000 0 1000
3.5e-07 0.053

STN1
0.04
0.02
0
-1000 0 1000
1.9e-06 0.088

EXOC3L1
0.04
0.02
0
-1000 0 1000
4.8e-07 0.055

FAM181B
0.04
0.02
0
-1000 0 1000
8.7e-07 0.11

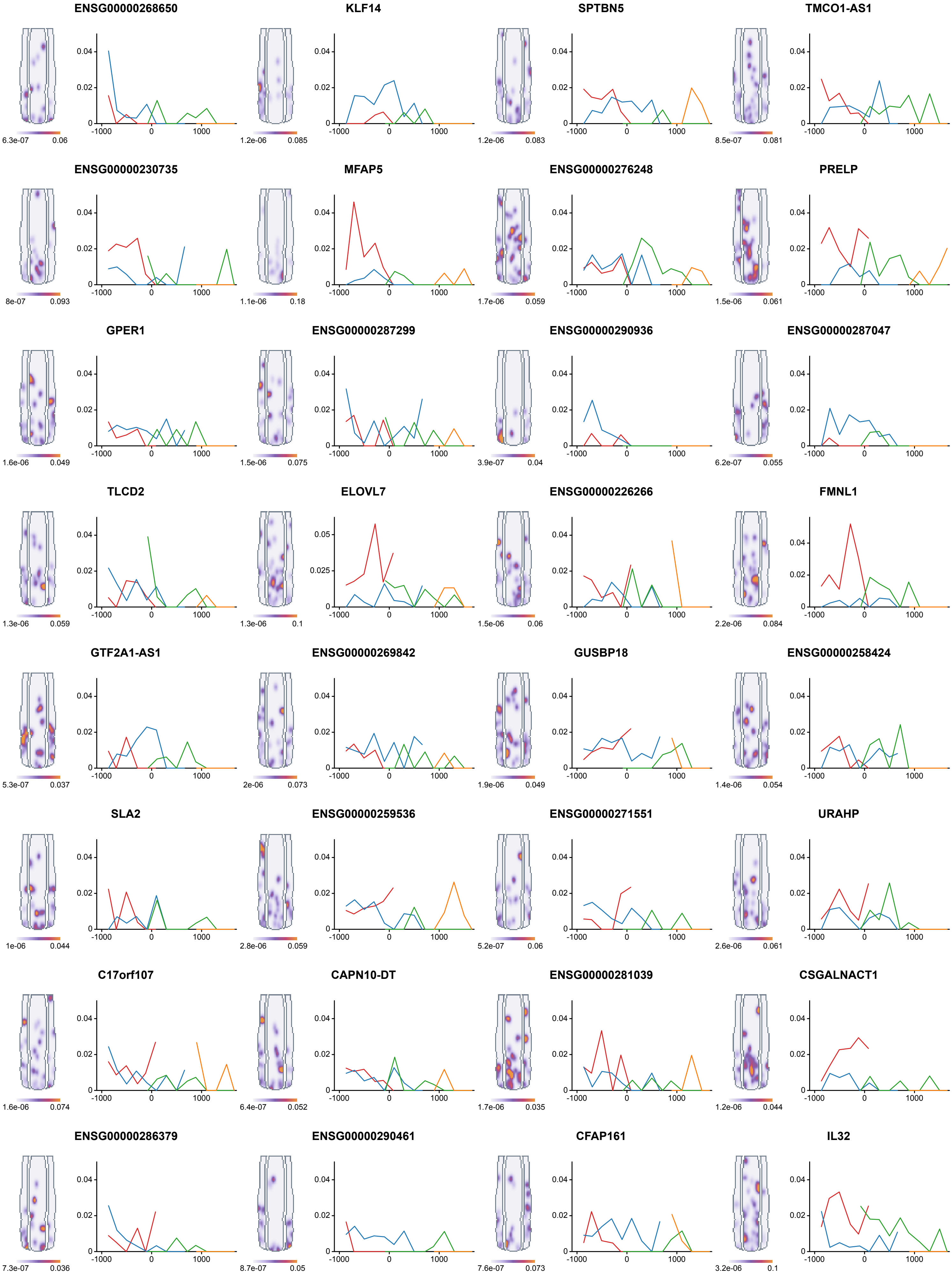

ENSG00000268650
0.04
0.02
0
-1000 0 1000
6.3e-07 0.06

KLF14
0.04
0.02
0
-1000 0 1000
1.2e-06 0.085

SPTBN5
0.04
0.02
0
-1000 0 1000
1.2e-06 0.083

TMCO1-AS1
0.04
0.02
0
-1000 0 1000
8.5e-07 0.081

ENSG00000230735
0.04
0.02
0
-1000 0 1000
8e-07 0.093

MFAP5
0.04
0.02
0
-1000 0 1000
1.1e-06 0.18

ENSG00000276248
0.04
0.02
0
-1000 0 1000
1.7e-06 0.059

PRELP
0.04
0.02
0
-1000 0 1000
1.5e-06 0.061

GPER1
0.04
0.02
0
-1000 0 1000
1.6e-06 0.049

ENSG00000287299
0.04
0.02
0
-1000 0 1000
1.5e-06 0.075

ENSG00000290936
0.04
0.02
0
-1000 0 1000
3.9e-07 0.04

ENSG00000287047
0.04
0.02
0
-1000 0 1000
6.2e-07 0.055

TLCD2
0.04
0.02
0
-1000 0 1000
1.3e-06 0.059

ELOVL7
0.05
0.025
0
-1000 0 1000
1.3e-06 0.1

ENSG00000226266
0.04
0.02
0
-1000 0 1000
1.5e-06 0.06

FMNL1
0.04
0.02
0
-1000 0 1000
2.2e-06 0.084

GTF2A1-AS1
0.04
0.02
0
-1000 0 1000
5.3e-07 0.037

ENSG00000269842
0.04
0.02
0
-1000 0 1000
2e-06 0.073

GUSBP18
0.04
0.02
0
-1000 0 1000
1.9e-06 0.049

ENSG00000258424
0.04
0.02
0
-1000 0 1000
1.4e-06 0.054

SLA2
0.04
0.02
0
-1000 0 1000
1e-06 0.044

ENSG00000259536
0.04
0.02
0
-1000 0 1000
2.8e-06 0.059

ENSG00000271551
0.04
0.02
0
-1000 0 1000
5.2e-07 0.06

URAHP
0.04
0.02
0
-1000 0 1000
2.6e-06 0.061

C17orf107
0.04
0.02
0
-1000 0 1000
1.6e-06 0.074

CAPN10-DT
0.04
0.02
0
-1000 0 1000
6.4e-07 0.052

ENSG00000281039
0.04
0.02
0
-1000 0 1000
1.7e-06 0.035

CSGALNACT1
0.04
0.02
0
-1000 0 1000
1.2e-06 0.044

ENSG00000286379
0.04
0.02
0
-1000 0 1000
7.3e-07 0.036

ENSG00000290461
0.04
0.02
0
-1000 0 1000
8.7e-07 0.05

CFAP161
0.04
0.02
0
-1000 0 1000
7.6e-07 0.073

IL32
0.04
0.02
0
-1000 0 1000
3.2e-06 0.1

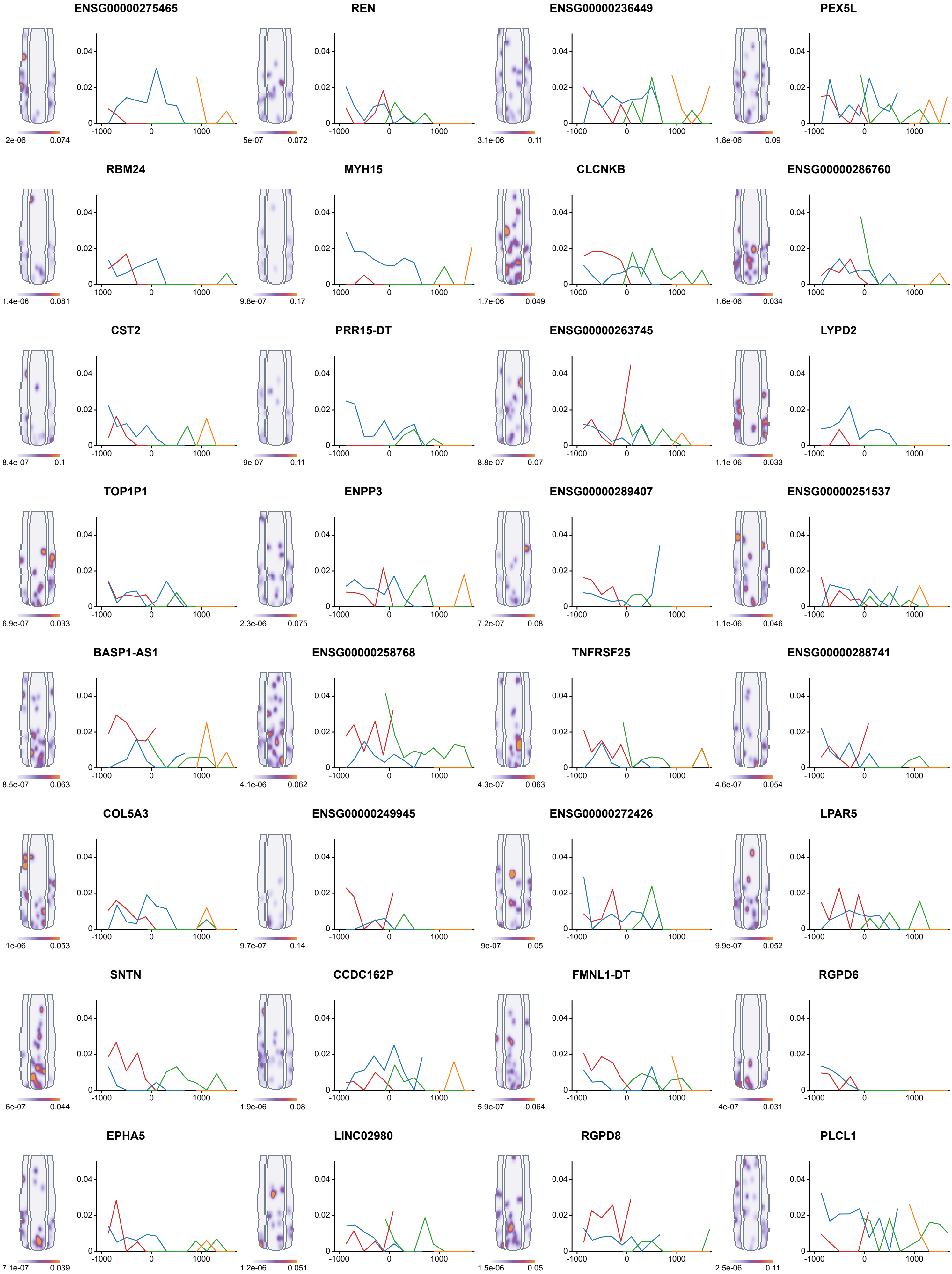

ENSG00000275465
2e-06 0.074
0.04
0.02
0
-1000 0 1000
REN
5e-07 0.072
0.04
0.02
0
-1000 0 1000
ENSG00000236449
3.1e-06 0.11
0.04
0.02
0
-1000 0 1000
PEX5L
1.8e-06 0.09
0.04
0.02
0
-1000 0 1000
RBM24
1.4e-06 0.081
0.04
0.02
0
-1000 0 1000
MYH15
9.8e-07 0.17
0.04
0.02
0
-1000 0 1000
CLCNKB
1.7e-06 0.049
0.04
0.02
0
-1000 0 1000
ENSG00000286760
1.6e-06 0.034
0.04
0.02
0
-1000 0 1000
CST2
8.4e-07 0.1
0.04
0.02
0
-1000 0 1000
PRR15-DT
9e-07 0.11
0.04
0.02
0
-1000 0 1000
ENSG00000263745
8.8e-07 0.07
0.04
0.02
0
-1000 0 1000
LYPD2
1.1e-06 0.033
0.04
0.02
0
-1000 0 1000
TOP1P1
6.9e-07 0.033
0.04
0.02
0
-1000 0 1000
ENPP3
2.3e-06 0.075
0.04
0.02
0
-1000 0 1000
ENSG00000289407
7.2e-07 0.08
0.04
0.02
0
-1000 0 1000
ENSG00000251537
1.1e-06 0.046
0.04
0.02
0
-1000 0 1000
BASP1-AS1
8.5e-07 0.063
0.04
0.02
0
-1000 0 1000
ENSG00000258768
4.1e-06 0.062
0.04
0.02
0
-1000 0 1000
TNFRSF25
4.3e-07 0.063
0.04
0.02
0
-1000 0 1000
ENSG00000288741
4.6e-07 0.054
0.04
0.02
0
-1000 0 1000
COL5A3
1e-06 0.053
0.04
0.02
0
-1000 0 1000
ENSG00000249945
9.7e-07 0.14
0.04
0.02
0
-1000 0 1000
ENSG00000272426
9e-07 0.05
0.04
0.02
0
-1000 0 1000
LPAR5
9.9e-07 0.052
0.04
0.02
0
-1000 0 1000
SNTN
6e-07 0.044
0.04
0.02
0
-1000 0 1000
CCDC162P
1.9e-06 0.08
0.04
0.02
0
-1000 0 1000
FMNL1-DT
5.9e-07 0.064
0.04
0.02
0
-1000 0 1000
RGPD6
4e-07 0.031
0.04
0.02
0
-1000 0 1000
EPHA5
7.1e-07 0.039
0.04
0.02
0
-1000 0 1000
LINC02980
1.2e-06 0.051
0.04
0.02
0
-1000 0 1000
RGPD8
1.5e-06 0.05
0.04
0.02
0
-1000 0 1000
PLCL1
2.5e-06 0.11
0.04
0.02
0
-1000 0 1000

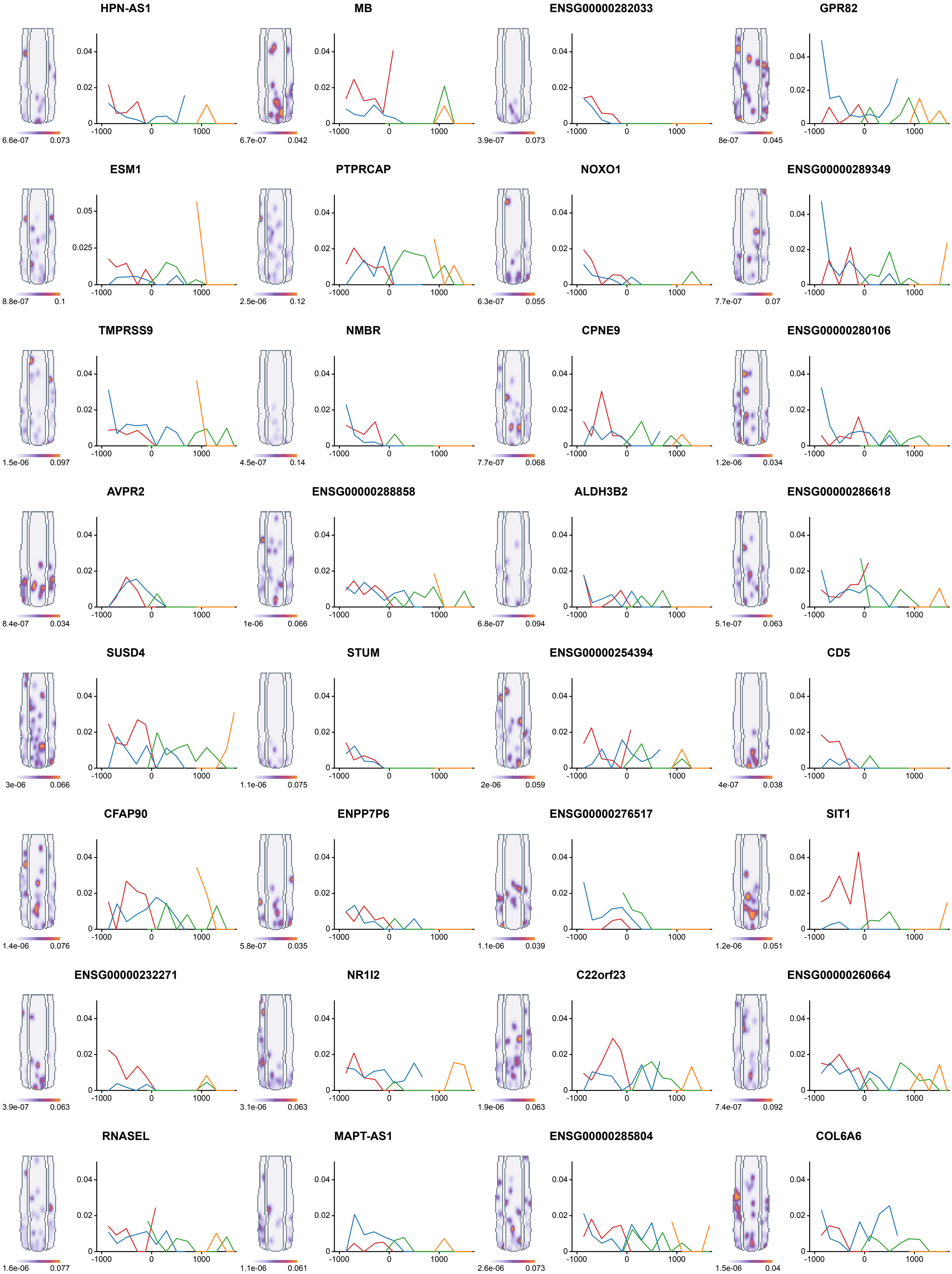

HPN-AS1
0.04
0.02
0
-1000 0 1000
6.6e-07 0.073
MB
0.04
0.02
0
-1000 0 1000
6.7e-07 0.042
ENSG00000282033
0.04
0.02
0
-1000 0 1000
3.9e-07 0.073
GPR82
0.04
0.02
0
-1000 0 1000
8e-07 0.045
ESM1
0.05
0.025
0
-1000 0 1000
8.8e-07 0.1
PTPRCAP
0.04
0.02
0
-1000 0 1000
2.5e-06 0.12
NOXO1
0.04
0.02
0
-1000 0 1000
6.3e-07 0.055
ENSG00000289349
0.04
0.02
0
-1000 0 1000
7.7e-07 0.07
TMPRSS9
0.04
0.02
0
-1000 0 1000
1.5e-06 0.097
NMBR
0.04
0.02
0
-1000 0 1000
4.5e-07 0.14
CPNE9
0.04
0.02
0
-1000 0 1000
7.7e-07 0.068
ENSG00000280106
0.04
0.02
0
-1000 0 1000
1.2e-06 0.034
AVPR2
0.04
0.02
0
-1000 0 1000
8.4e-07 0.034
ENSG00000288858
0.04
0.02
0
-1000 0 1000
1e-06 0.066
ALDH3B2
0.04
0.02
0
-1000 0 1000
6.8e-07 0.094
ENSG00000286618
0.04
0.02
0
-1000 0 1000
5.1e-07 0.063
SUSD4
0.04
0.02
0
-1000 0 1000
3e-06 0.066
STUM
0.04
0.02
0
-1000 0 1000
1.1e-06 0.075
ENSG00000254394
0.04
0.02
0
-1000 0 1000
2e-06 0.059
CD5
0.04
0.02
0
-1000 0 1000
4e-07 0.038
CFAP90
0.04
0.02
0
-1000 0 1000
1.4e-06 0.076
ENPP7P6
0.04
0.02
0
-1000 0 1000
5.8e-07 0.035
ENSG00000276517
0.04
0.02
0
-1000 0 1000
1.1e-06 0.039
SIT1
0.04
0.02
0
-1000 0 1000
1.2e-06 0.051
ENSG00000232271
0.04
0.02
0
-1000 0 1000
3.9e-07 0.063
NR1I2
0.04
0.02
0
-1000 0 1000
3.1e-06 0.063
C22orf23
0.04
0.02
0
-1000 0 1000
1.9e-06 0.063
ENSG00000260664
0.04
0.02
0
-1000 0 1000
7.4e-07 0.092
RNASEL
0.04
0.02
0
-1000 0 1000
1.6e-06 0.077
MAPT-AS1
0.04
0.02
0
-1000 0 1000
1.1e-06 0.061
ENSG00000285804
0.04
0.02
0
-1000 0 1000
2.6e-06 0.073
COL6A6
0.04
0.02
0
-1000 0 1000
1.5e-06 0.04

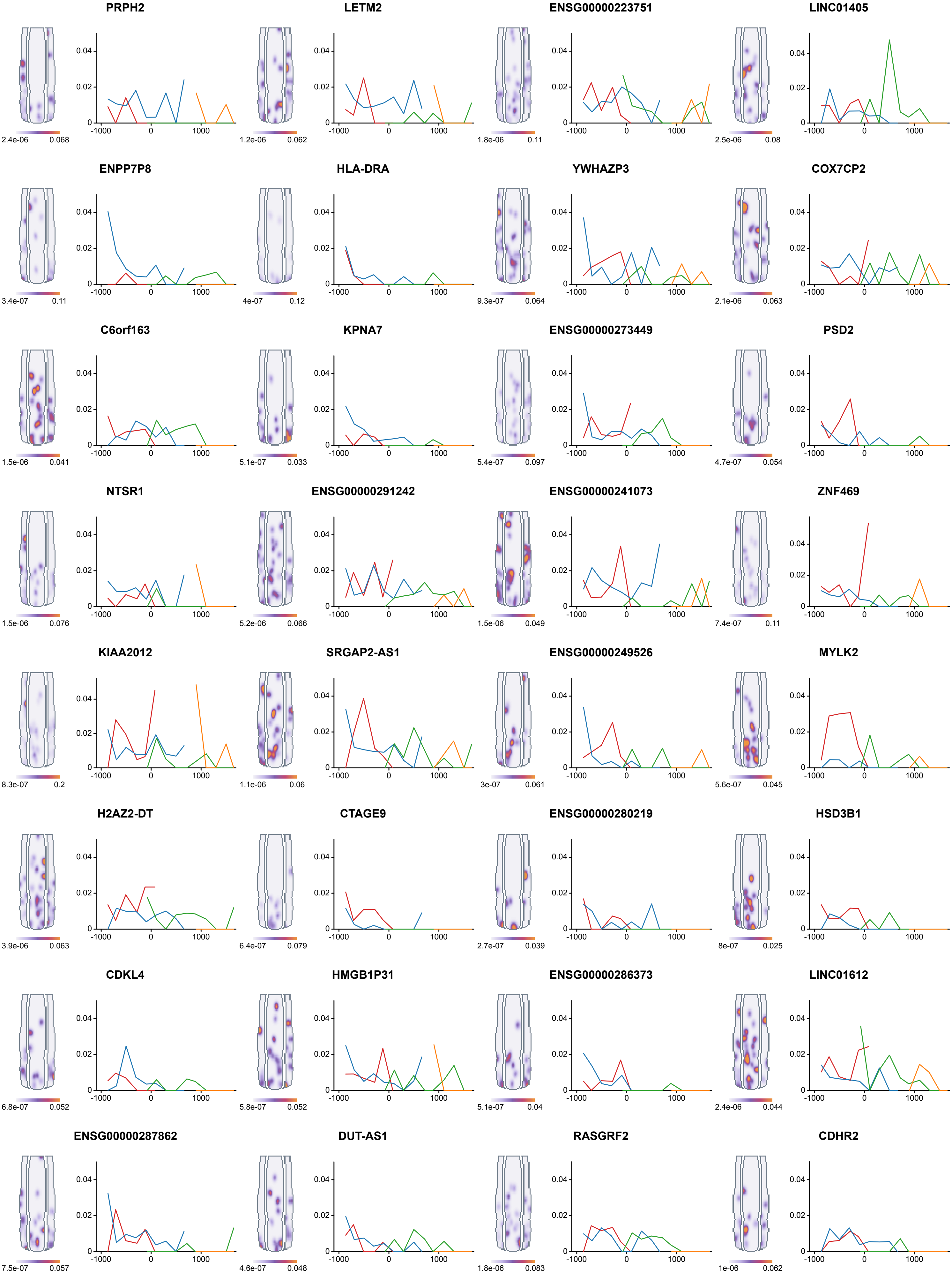

PRPH2
0.04
0.02
0
-1000 0 1000
2.4e-06 0.068

LETM2
0.04
0.02
0
-1000 0 1000
1.2e-06 0.062

ENSG00000223751
0.04
0.02
0
-1000 0 1000
1.8e-06 0.11

LINC01405
0.04
0.02
0
-1000 0 1000
2.5e-06 0.08

ENPP7P8
0.04
0.02
0
-1000 0 1000
3.4e-07 0.11

HLA-DRA
0.04
0.02
0
-1000 0 1000
4e-07 0.12

YWHAZP3
0.04
0.02
0
-1000 0 1000
9.3e-07 0.064

COX7CP2
0.04
0.02
0
-1000 0 1000
2.1e-06 0.063

C6orf163
0.04
0.02
0
-1000 0 1000
1.5e-06 0.041

KPNA7
0.04
0.02
0
-1000 0 1000
5.1e-07 0.033

ENSG00000273449
0.04
0.02
0
-1000 0 1000
5.4e-07 0.097

PSD2
0.04
0.02
0
-1000 0 1000
4.7e-07 0.054

NTSR1
0.04
0.02
0
-1000 0 1000
1.5e-06 0.076

ENSG00000291242
0.04
0.02
0
-1000 0 1000
5.2e-06 0.066

ENSG00000241073
0.04
0.02
0
-1000 0 1000
1.5e-06 0.049

ZNF469
0.04
0.02
0
-1000 0 1000
7.4e-07 0.11

KIAA2012
0.04
0.02
0
-1000 0 1000
8.3e-07 0.2

SRGAP2-AS1
0.04
0.02
0
-1000 0 1000
1.1e-06 0.06

ENSG00000249526
0.04
0.02
0
-1000 0 1000
3e-07 0.061

MYLK2
0.04
0.02
0
-1000 0 1000
5.6e-07 0.045

H2AZ2-DT
0.04
0.02
0
-1000 0 1000
3.9e-06 0.063

CTAGE9
0.04
0.02
0
-1000 0 1000
6.4e-07 0.079

ENSG00000280219
0.04
0.02
0
-1000 0 1000
2.7e-07 0.039

HSD3B1
0.04
0.02
0
-1000 0 1000
8e-07 0.025

CDKL4
0.04
0.02
0
-1000 0 1000
6.8e-07 0.052

HMGB1P31
0.04
0.02
0
-1000 0 1000
5.8e-07 0.052

ENSG00000286373
0.04
0.02
0
-1000 0 1000
5.1e-07 0.04

LINC01612
0.04
0.02
0
-1000 0 1000
2.4e-06 0.044

ENSG00000287862
0.04
0.02
0
-1000 0 1000
7.5e-07 0.057

DUT-AS1
0.04
0.02
0
-1000 0 1000
4.6e-07 0.048

RASGRF2
0.04
0.02
0
-1000 0 1000
1.8e-06 0.083

CDHR2
0.04
0.02
0
-1000 0 1000
1e-06 0.062

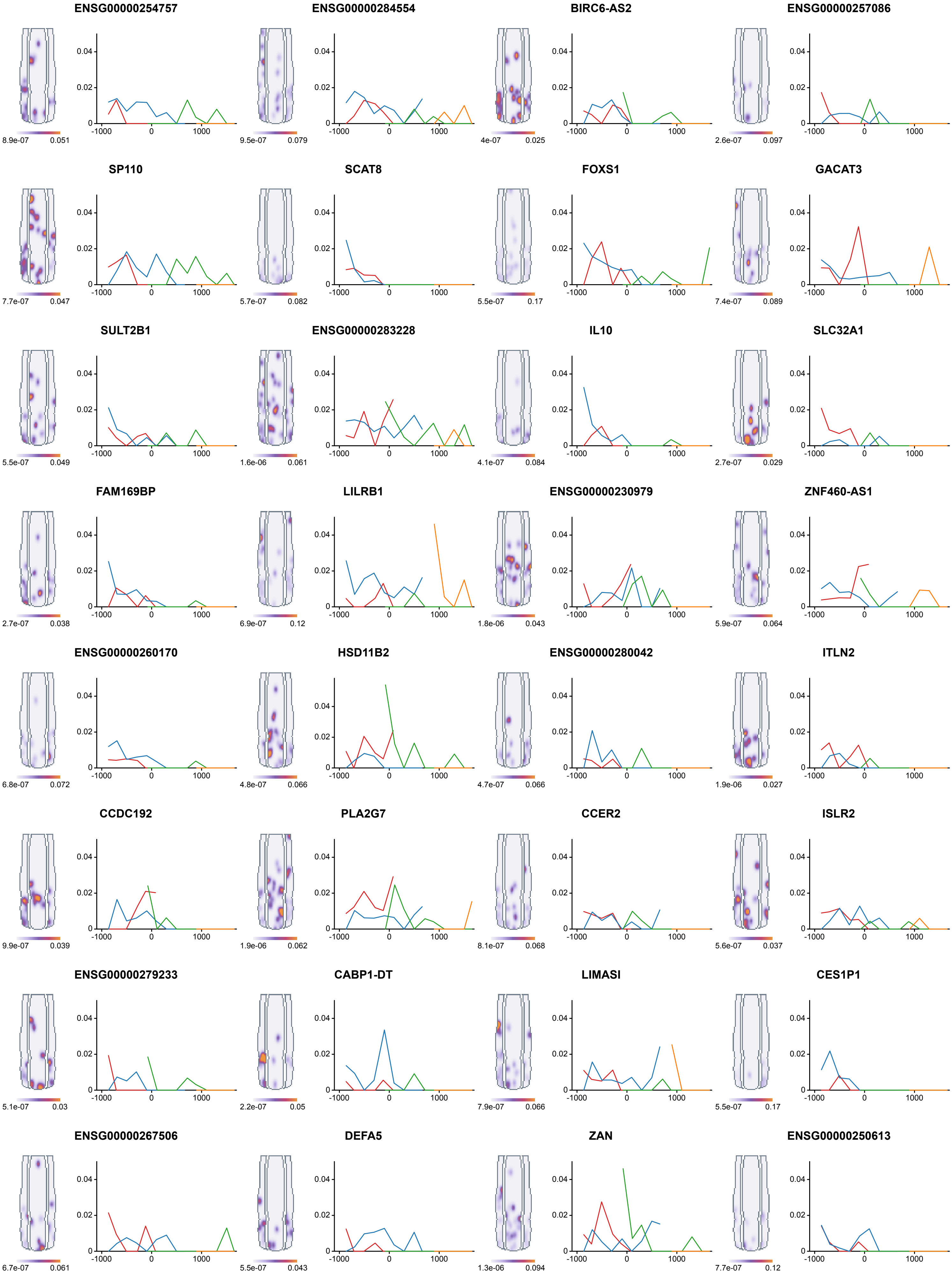

ENSG00000254757
0.04
0.02
0
-1000 0 1000
8.9e-07 0.051

ENSG00000284554
0.04
0.02
0
-1000 0 1000
9.5e-07 0.079

BIRC6-AS2
0.04
0.02
0
-1000 0 1000
4e-07 0.025

ENSG00000257086
0.04
0.02
0
-1000 0 1000
2.6e-07 0.097

SP110
0.04
0.02
0
-1000 0 1000
7.7e-07 0.047

SCAT8
0.04
0.02
0
-1000 0 1000
5.7e-07 0.082

FOXS1
0.04
0.02
0
-1000 0 1000
5.5e-07 0.17

GACAT3
0.04
0.02
0
-1000 0 1000
7.4e-07 0.089

SULT2B1
0.04
0.02
0
-1000 0 1000
5.5e-07 0.049

ENSG00000283228
0.04
0.02
0
-1000 0 1000
1.6e-06 0.061

IL10
0.04
0.02
0
-1000 0 1000
4.1e-07 0.084

SLC32A1
0.04
0.02
0
-1000 0 1000
2.7e-07 0.029

FAM169BP
0.04
0.02
0
-1000 0 1000
2.7e-07 0.038

LILRB1
0.04
0.02
0
-1000 0 1000
6.9e-07 0.12

ENSG00000230979
0.04
0.02
0
-1000 0 1000
1.8e-06 0.043

ZNF460-AS1
0.04
0.02
0
-1000 0 1000
5.9e-07 0.064

ENSG00000260170
0.04
0.02
0
-1000 0 1000
6.8e-07 0.072

HSD11B2
0.04
0.02
0
-1000 0 1000
4.8e-07 0.066

ENSG00000280042
0.04
0.02
0
-1000 0 1000
4.7e-07 0.066

ITLN2
0.04
0.02
0
-1000 0 1000
1.9e-06 0.027

CCDC192
0.04
0.02
0
-1000 0 1000
9.9e-07 0.039

PLA2G7
0.04
0.02
0
-1000 0 1000
1.9e-06 0.062

CCER2
0.04
0.02
0
-1000 0 1000
8.1e-07 0.068

ISLR2
0.04
0.02
0
-1000 0 1000
5.6e-07 0.037

ENSG00000279233
0.04
0.02
0
-1000 0 1000
5.1e-07 0.03

CABP1-DT
0.04
0.02
0
-1000 0 1000
2.2e-07 0.05

LIMASI
0.04
0.02
0
-1000 0 1000
7.9e-07 0.066

CES1P1
0.04
0.02
0
-1000 0 1000
5.5e-07 0.17

ENSG00000267506
0.04
0.02
0
-1000 0 1000
6.7e-07 0.061

DEFA5
0.04
0.02
0
-1000 0 1000
5.5e-07 0.043

ZAN
0.04
0.02
0
-1000 0 1000
1.3e-06 0.094

ENSG00000250613
0.04
0.02
0
-1000 0 1000
7.7e-07 0.12

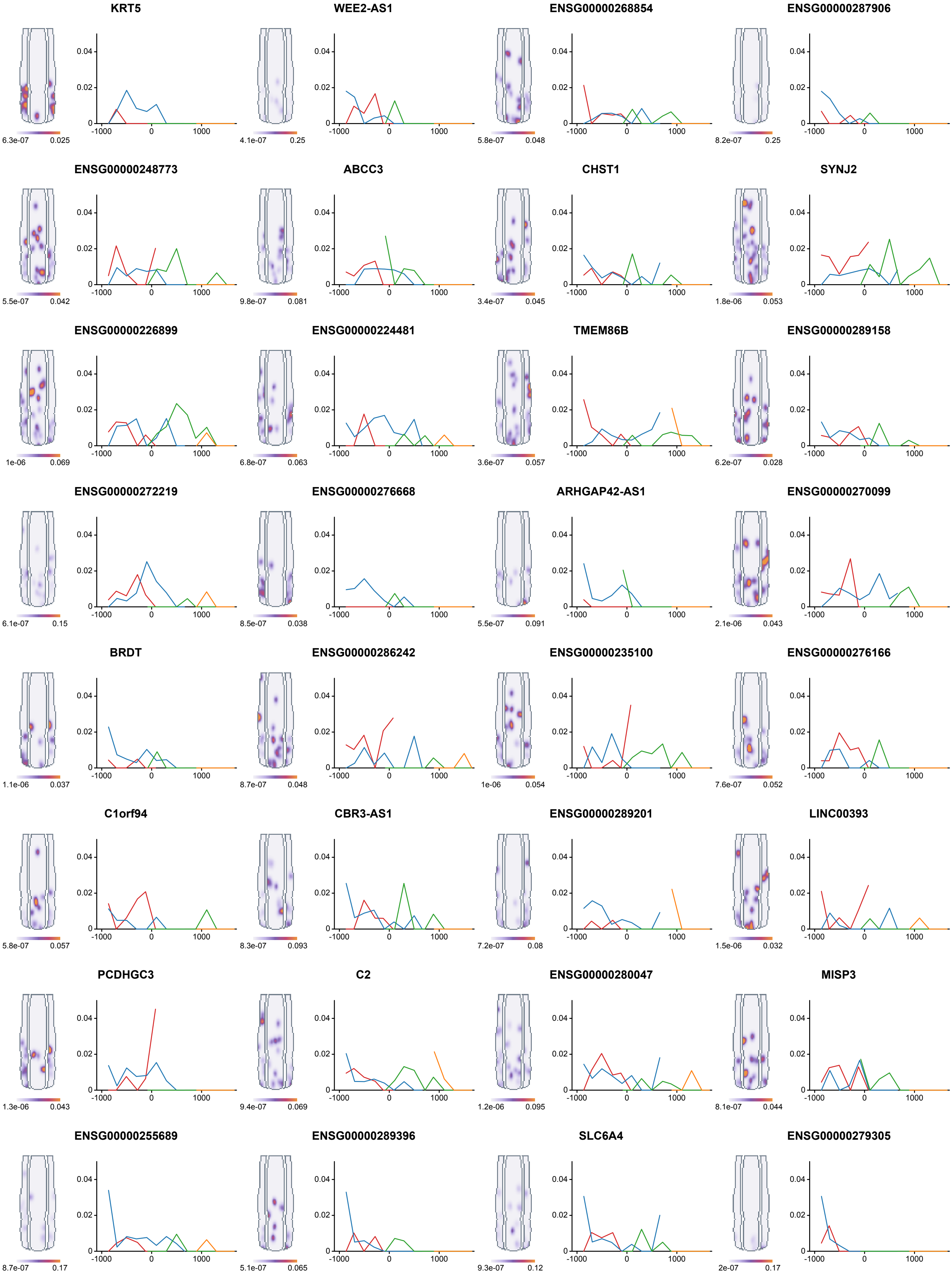

KRT5
0.04
0.02
0
-1000 0 1000
6.3e-07 0.025

WEE2-AS1
0.04
0.02
0
-1000 0 1000
4.1e-07 0.25

ENSG00000268854
0.04
0.02
0
-1000 0 1000
5.8e-07 0.048

ENSG00000287906
0.04
0.02
0
-1000 0 1000
8.2e-07 0.25

ENSG00000248773
0.04
0.02
0
-1000 0 1000
5.5e-07 0.042

ABCC3
0.04
0.02
0
-1000 0 1000
9.8e-07 0.081

CHST1
0.04
0.02
0
-1000 0 1000
3.4e-07 0.045

SYNJ2
0.04
0.02
0
-1000 0 1000
1.8e-06 0.053

ENSG00000226899
0.04
0.02
0
-1000 0 1000
1e-06 0.069

ENSG00000224481
0.04
0.02
0
-1000 0 1000
6.8e-07 0.063

TMEM86B
0.04
0.02
0
-1000 0 1000
3.6e-07 0.057

ENSG00000289158
0.04
0.02
0
-1000 0 1000
6.2e-07 0.028

ENSG00000272219
0.04
0.02
0
-1000 0 1000
6.1e-07 0.15

ENSG00000276668
0.04
0.02
0
-1000 0 1000
8.5e-07 0.038

ARHGAP42-AS1
0.04
0.02
0
-1000 0 1000
5.5e-07 0.091

ENSG00000270099
0.04
0.02
0
-1000 0 1000
2.1e-06 0.043

BRDT
0.04
0.02
0
-1000 0 1000
1.1e-06 0.037

ENSG00000286242
0.04
0.02
0
-1000 0 1000
8.7e-07 0.048

ENSG00000235100
0.04
0.02
0
-1000 0 1000
1e-06 0.054

ENSG00000276166
0.04
0.02
0
-1000 0 1000
7.6e-07 0.052

C1orf94
0.04
0.02
0
-1000 0 1000
5.8e-07 0.057

CBR3-AS1
0.04
0.02
0
-1000 0 1000
8.3e-07 0.093

ENSG00000289201
0.04
0.02
0
-1000 0 1000
7.2e-07 0.08

LINC00393
0.04
0.02
0
-1000 0 1000
1.5e-06 0.032

PCDHGC3
0.04
0.02
0
-1000 0 1000
1.3e-06 0.043

C2
0.04
0.02
0
-1000 0 1000
9.4e-07 0.069

ENSG00000280047
0.04
0.02
0
-1000 0 1000
1.2e-06 0.095

MISP3
0.04
0.02
0
-1000 0 1000
8.1e-07 0.044

ENSG00000255689
0.04
0.02
0
-1000 0 1000
8.7e-07 0.17

ENSG00000289396
0.04
0.02
0
-1000 0 1000
5.1e-07 0.065

SLC6A4
0.04
0.02
0
-1000 0 1000
9.3e-07 0.12

ENSG00000279305
0.04
0.02
0
-1000 0 1000
2e-07 0.17

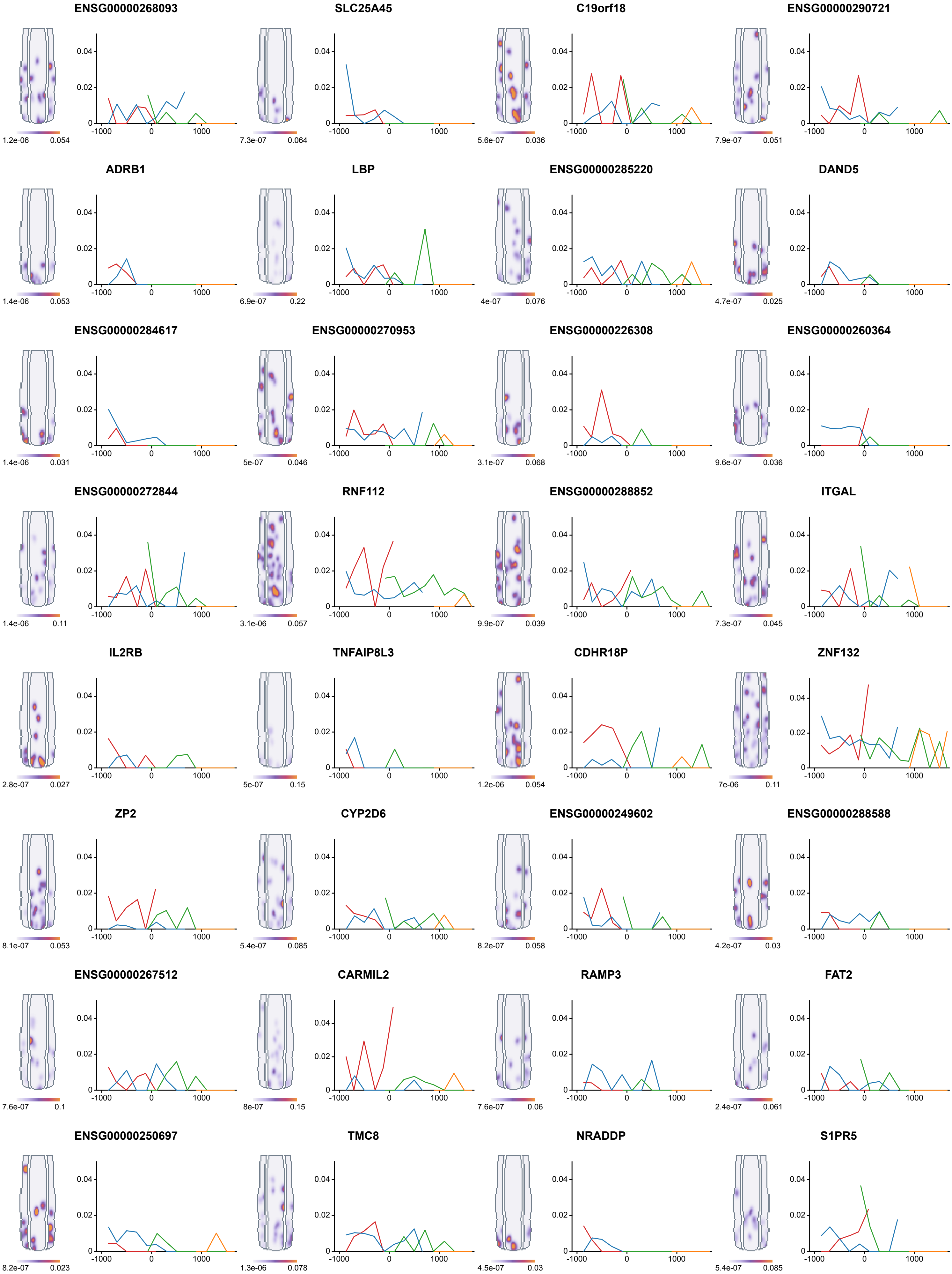

ENSG00000268093
0.04
0.02
0
-1000 0 1000
1.2e-06 0.054

SLC25A45
0.04
0.02
0
-1000 0 1000
7.3e-07 0.064

C19orf18
0.04
0.02
0
-1000 0 1000
5.6e-07 0.036

ENSG00000290721
0.04
0.02
0
-1000 0 1000
7.9e-07 0.051

ADRB1
0.04
0.02
0
-1000 0 1000
1.4e-06 0.053

LBP
0.04
0.02
0
-1000 0 1000
6.9e-07 0.22

ENSG00000285220
0.04
0.02
0
-1000 0 1000
4e-07 0.076

DAND5
0.04
0.02
0
-1000 0 1000
4.7e-07 0.025

ENSG00000284617
0.04
0.02
0
-1000 0 1000
1.4e-06 0.031

ENSG00000270953
0.04
0.02
0
-1000 0 1000
5e-07 0.046

ENSG00000226308
0.04
0.02
0
-1000 0 1000
3.1e-07 0.068

ENSG00000260364
0.04
0.02
0
-1000 0 1000
9.6e-07 0.036

ENSG00000272844
0.04
0.02
0
-1000 0 1000
1.4e-06 0.11

RNF112
0.04
0.02
0
-1000 0 1000
3.1e-06 0.057

ENSG00000288852
0.04
0.02
0
-1000 0 1000
9.9e-07 0.039

ITGAL
0.04
0.02
0
-1000 0 1000
7.3e-07 0.045

IL2RB
0.04
0.02
0
-1000 0 1000
2.8e-07 0.027

TNFAIP8L3
0.04
0.02
0
-1000 0 1000
5e-07 0.15

CDHR18P
0.04
0.02
0
-1000 0 1000
1.2e-06 0.054

ZNF132
0.04
0.02
0
-1000 0 1000
7e-06 0.11

ZP2
0.04
0.02
0
-1000 0 1000
8.1e-07 0.053

CYP2D6
0.04
0.02
0
-1000 0 1000
5.4e-07 0.085

ENSG00000249602
0.04
0.02
0
-1000 0 1000
8.2e-07 0.058

ENSG00000288588
0.04
0.02
0
-1000 0 1000
4.2e-07 0.03

ENSG00000267512
0.04
0.02
0
-1000 0 1000
7.6e-07 0.1

CARMIL2
0.04
0.02
0
-1000 0 1000
8e-07 0.15

RAMP3
0.04
0.02
0
-1000 0 1000
7.6e-07 0.06

FAT2
0.04
0.02
0
-1000 0 1000
2.4e-07 0.061

ENSG00000250697
0.04
0.02
0
-1000 0 1000
8.2e-07 0.023

TMC8
0.04
0.02
0
-1000 0 1000
1.3e-06 0.078

NRADDP
0.04
0.02
0
-1000 0 1000
4.5e-07 0.03

S1PR5
0.04
0.02
0
-1000 0 1000
5.4e-07 0.085

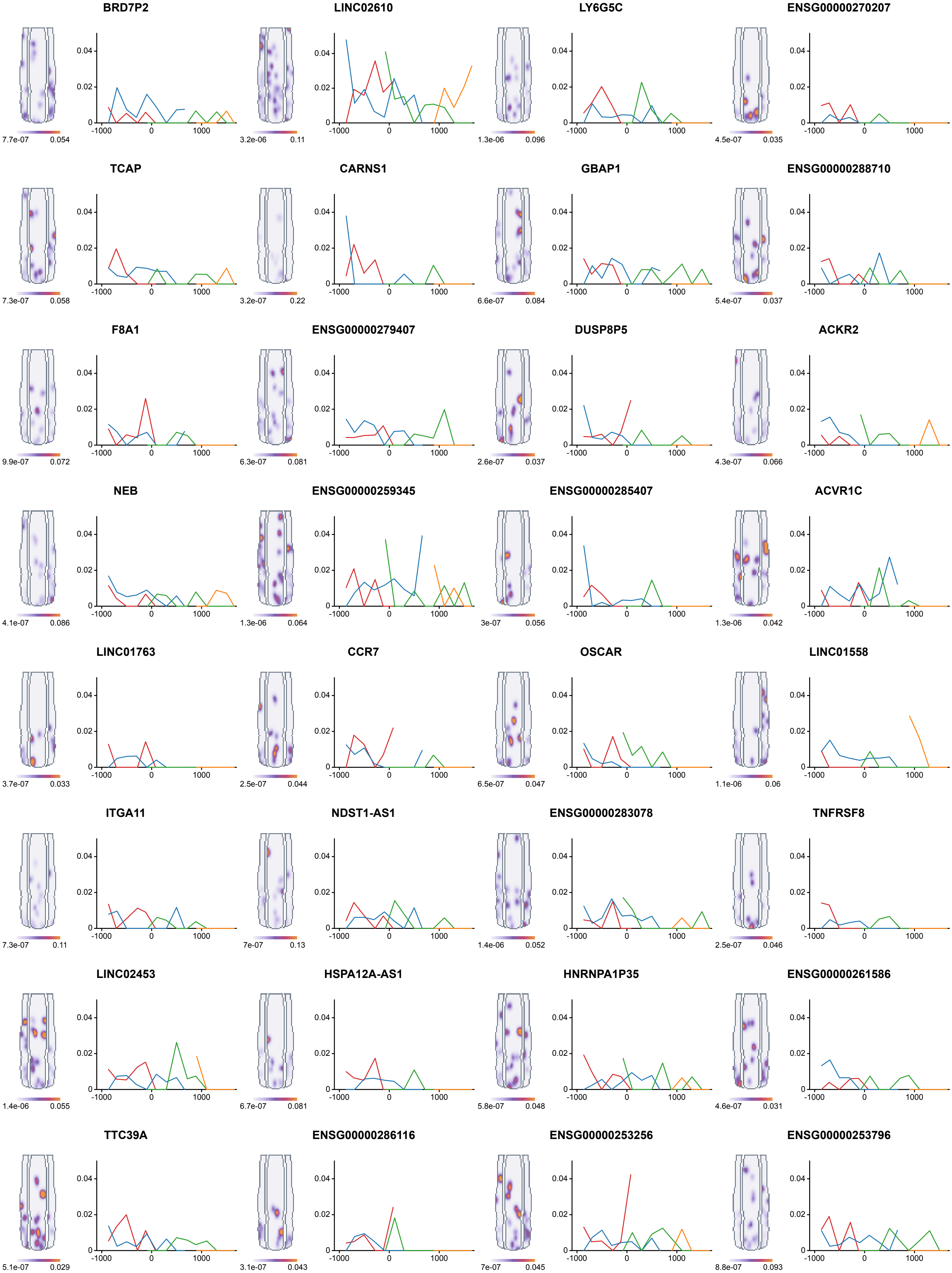

BRD7P2
0.04 0.02 0
-1000 0 1000
7.7e-07 0.054
LINC02610
0.04 0.02 0
-1000 0 1000
3.2e-06 0.11
LY6G5C
0.04 0.02 0
-1000 0 1000
1.3e-06 0.096
ENSG00000270207
0.04 0.02 0
-1000 0 1000
4.5e-07 0.035
TCAP
0.04 0.02 0
-1000 0 1000
7.3e-07 0.058
CARNS1
0.04 0.02 0
-1000 0 1000
3.2e-07 0.22
GBAP1
0.04 0.02 0
-1000 0 1000
6.6e-07 0.084
ENSG00000288710
0.04 0.02 0
-1000 0 1000
5.4e-07 0.037
F8A1
0.04 0.02 0
-1000 0 1000
9.9e-07 0.072
ENSG00000279407
0.04 0.02 0
-1000 0 1000
6.3e-07 0.081
DUSP8P5
0.04 0.02 0
-1000 0 1000
2.6e-07 0.037
ACKR2
0.04 0.02 0
-1000 0 1000
4.3e-07 0.066
NEB
0.04 0.02 0
-1000 0 1000
4.1e-07 0.086
ENSG00000259345
0.04 0.02 0
-1000 0 1000
1.3e-06 0.064
ENSG00000285407
0.04 0.02 0
-1000 0 1000
3e-07 0.056
ACVR1C
0.04 0.02 0
-1000 0 1000
1.3e-06 0.042
LINC01763
0.04 0.02 0
-1000 0 1000
3.7e-07 0.033
CCR7
0.04 0.02 0
-1000 0 1000
2.5e-07 0.044
OSCAR
0.04 0.02 0
-1000 0 1000
6.5e-07 0.047
LINC01558
0.04 0.02 0
-1000 0 1000
1.1e-06 0.06
ITGA11
0.04 0.02 0
-1000 0 1000
7.3e-07 0.11
NDST1-AS1
0.04 0.02 0
-1000 0 1000
7e-07 0.13
ENSG00000283078
0.04 0.02 0
-1000 0 1000
1.4e-06 0.052
TNFRSF8
0.04 0.02 0
-1000 0 1000
2.5e-07 0.046
LINC02453
0.04 0.02 0
-1000 0 1000
1.4e-06 0.055
HSPA12A-AS1
0.04 0.02 0
-1000 0 1000
6.7e-07 0.081
HNRNPA1P35
0.04 0.02 0
-1000 0 1000
5.8e-07 0.048
ENSG00000261586
0.04 0.02 0
-1000 0 1000
4.6e-07 0.031
TTC39A
0.04 0.02 0
-1000 0 1000
5.1e-07 0.029
ENSG00000286116
0.04 0.02 0
-1000 0 1000
3.1e-07 0.043
ENSG00000253256
0.04 0.02 0
-1000 0 1000
7e-07 0.045
ENSG00000253796
0.04 0.02 0
-1000 0 1000
8.8e-07 0.093

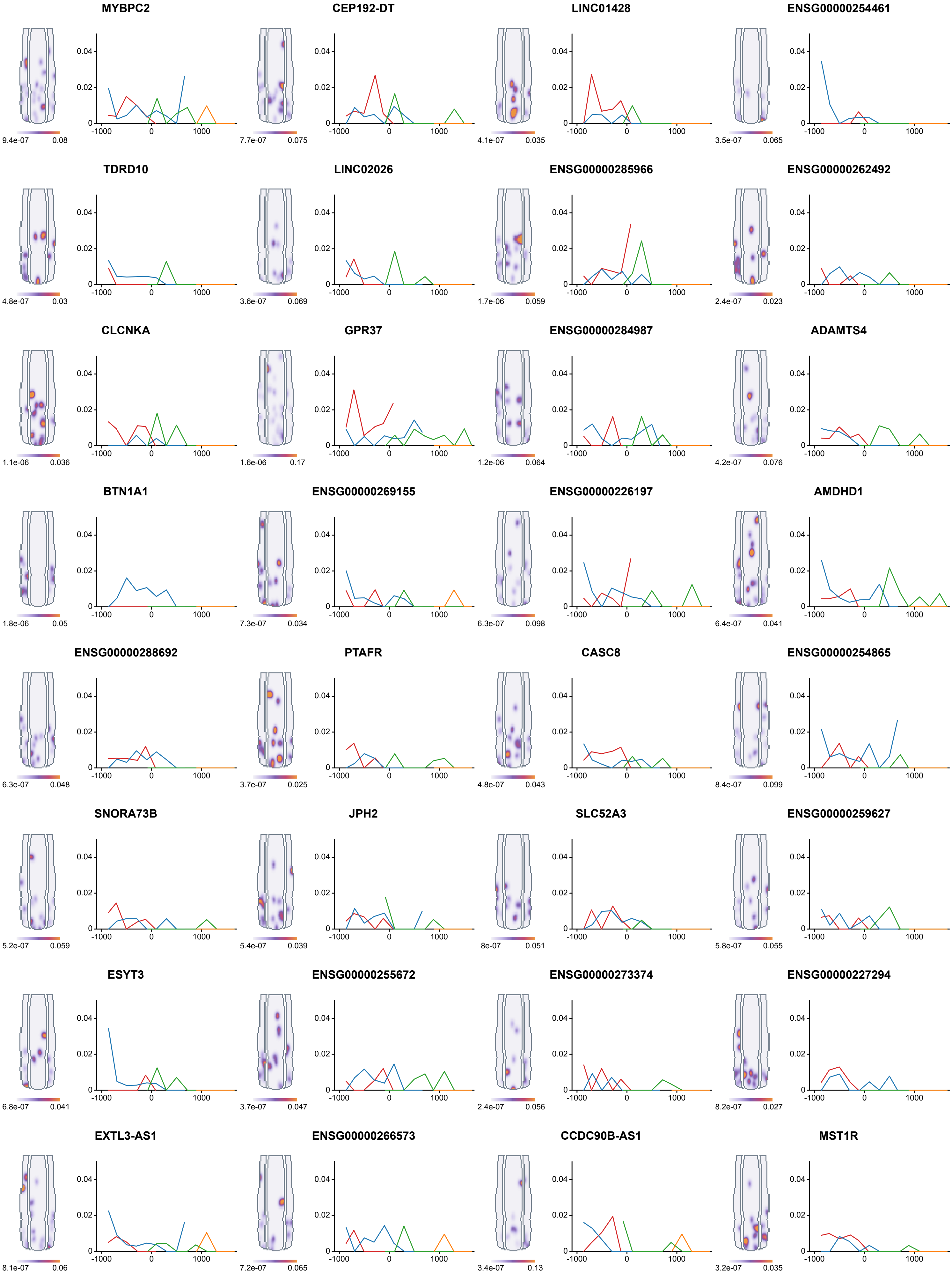

MYBPC2
0.04
0.02
0
-1000 0 1000
9.4e-07 0.08

CEP192-DT
0.04
0.02
0
-1000 0 1000
7.7e-07 0.075

LINC01428
0.04
0.02
0
-1000 0 1000
4.1e-07 0.035

ENSG00000254461
0.04
0.02
0
-1000 0 1000
3.5e-07 0.065

TDRD10
0.04
0.02
0
-1000 0 1000
4.8e-07 0.03

LINC02026
0.04
0.02
0
-1000 0 1000
3.6e-07 0.069

ENSG00000285966
0.04
0.02
0
-1000 0 1000
1.7e-06 0.059

ENSG00000262492
0.04
0.02
0
-1000 0 1000
2.4e-07 0.023

CLCNKA
0.04
0.02
0
-1000 0 1000
1.1e-06 0.036

GPR37
0.04
0.02
0
-1000 0 1000
1.6e-06 0.17

ENSG00000284987
0.04
0.02
0
-1000 0 1000
1.2e-06 0.064

ADAMTS4
0.04
0.02
0
-1000 0 1000
4.2e-07 0.076

BTN1A1
0.04
0.02
0
-1000 0 1000
1.8e-06 0.05

ENSG00000269155
0.04
0.02
0
-1000 0 1000
7.3e-07 0.034

ENSG00000226197
0.04
0.02
0
-1000 0 1000
6.3e-07 0.098

AMDHD1
0.04
0.02
0
-1000 0 1000
6.4e-07 0.041

ENSG00000288692
0.04
0.02
0
-1000 0 1000
6.3e-07 0.048

PTAFR
0.04
0.02
0
-1000 0 1000
3.7e-07 0.025

CASC8
0.04
0.02
0
-1000 0 1000
4.8e-07 0.043

ENSG00000254865
0.04
0.02
0
-1000 0 1000
8.4e-07 0.099

SNORA73B
0.04
0.02
0
-1000 0 1000
5.2e-07 0.059

JPH2
0.04
0.02
0
-1000 0 1000
5.4e-07 0.039

SLC52A3
0.04
0.02
0
-1000 0 1000
8e-07 0.051

ENSG00000259627
0.04
0.02
0
-1000 0 1000
5.8e-07 0.055

ESYT3
0.04
0.02
0
-1000 0 1000
6.8e-07 0.041

ENSG00000255672
0.04
0.02
0
-1000 0 1000
3.7e-07 0.047

ENSG00000273374
0.04
0.02
0
-1000 0 1000
2.4e-07 0.056

ENSG00000227294
0.04
0.02
0
-1000 0 1000
8.2e-07 0.027

EXTL3-AS1
0.04
0.02
0
-1000 0 1000
8.1e-07 0.06

ENSG00000266573
0.04
0.02
0
-1000 0 1000
7.2e-07 0.065

CCDC90B-AS1
0.04
0.02
0
-1000 0 1000
3.4e-07 0.13

MST1R
0.04
0.02
0
-1000 0 1000
3.2e-07 0.035

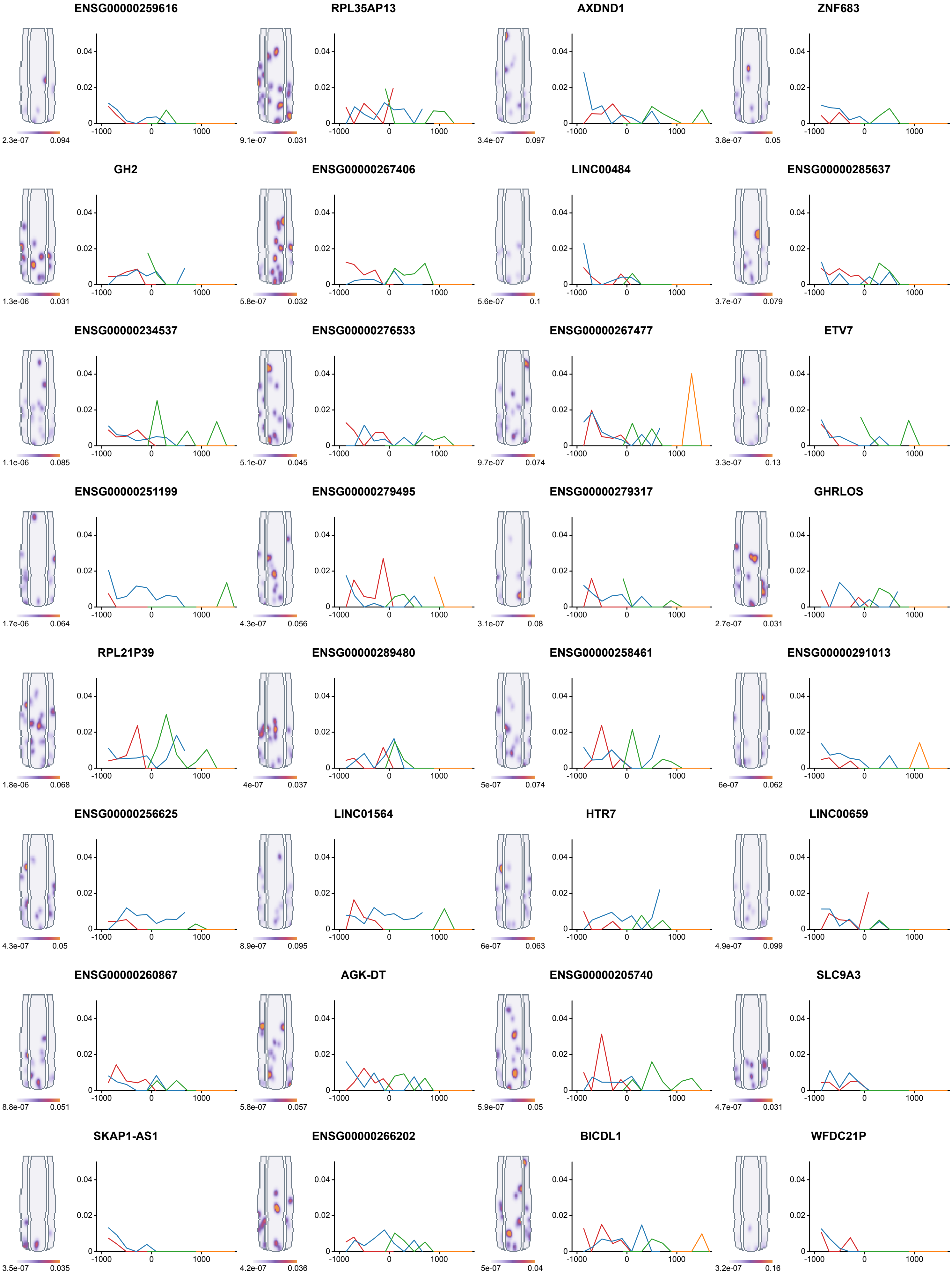

ENSG00000259616
0.04
0.02
0
-1000 0 1000
2.3e-07 0.094

RPL35AP13
0.04
0.02
0
-1000 0 1000
9.1e-07 0.031

AXDND1
0.04
0.02
0
-1000 0 1000
3.4e-07 0.097

ZNF683
0.04
0.02
0
-1000 0 1000
3.8e-07 0.05

GH2
0.04
0.02
0
-1000 0 1000
1.3e-06 0.031

ENSG00000267406
0.04
0.02
0
-1000 0 1000
5.8e-07 0.032

LINC00484
0.04
0.02
0
-1000 0 1000
5.6e-07 0.1

ENSG00000285637
0.04
0.02
0
-1000 0 1000
3.7e-07 0.079

ENSG00000234537
0.04
0.02
0
-1000 0 1000
1.1e-06 0.085

ENSG00000276533
0.04
0.02
0
-1000 0 1000
5.1e-07 0.045

ENSG00000267477
0.04
0.02
0
-1000 0 1000
9.7e-07 0.074

ETV7
0.04
0.02
0
-1000 0 1000
3.3e-07 0.13

ENSG00000251199
0.04
0.02
0
-1000 0 1000
1.7e-06 0.064

ENSG00000279495
0.04
0.02
0
-1000 0 1000
4.3e-07 0.056

ENSG00000279317
0.04
0.02
0
-1000 0 1000
3.1e-07 0.08

GHRLOS
0.04
0.02
0
-1000 0 1000
2.7e-07 0.031

RPL21P39
0.04
0.02
0
-1000 0 1000
1.8e-06 0.068

ENSG00000289480
0.04
0.02
0
-1000 0 1000
4e-07 0.037

ENSG00000258461
0.04
0.02
0
-1000 0 1000
5e-07 0.074

ENSG00000291013
0.04
0.02
0
-1000 0 1000
6e-07 0.062

ENSG00000256625
0.04
0.02
0
-1000 0 1000
4.3e-07 0.05

LINC01564
0.04
0.02
0
-1000 0 1000
8.9e-07 0.095

HTR7
0.04
0.02
0
-1000 0 1000
6e-07 0.063

LINC00659
0.04
0.02
0
-1000 0 1000
4.9e-07 0.099

ENSG00000260867
0.04
0.02
0
-1000 0 1000
8.8e-07 0.051

AGK-DT
0.04
0.02
0
-1000 0 1000
5.8e-07 0.057

ENSG00000205740
0.04
0.02
0
-1000 0 1000
5.9e-07 0.05

SLC9A3
0.04
0.02
0
-1000 0 1000
4.7e-07 0.031

SKAP1-AS1
0.04
0.02
0
-1000 0 1000
3.5e-07 0.035

ENSG00000266202
0.04
0.02
0
-1000 0 1000
4.2e-07 0.036

BICDL1
0.04
0.02
0
-1000 0 1000
5e-07 0.04

WFDC21P
0.04
0.02
0
-1000 0 1000
3.2e-07 0.16

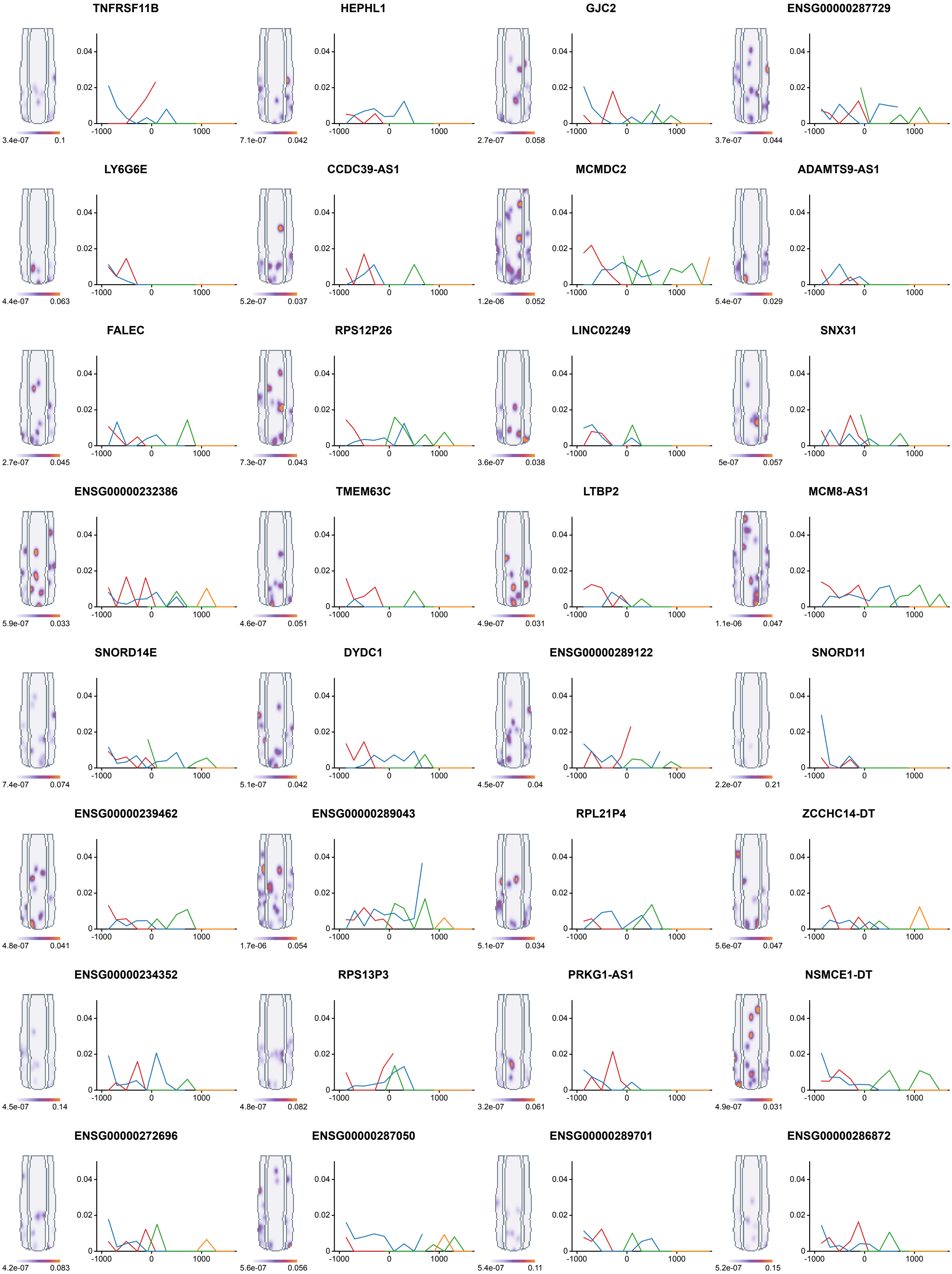

TNFRSF11B
0.04
0.02
0
-1000
0
1000
3.4e-07
0.1
HEPHL1
0.04
0.02
0
-1000
0
1000
7.1e-07
0.042
GJC2
0.04
0.02
0
-1000
0
1000
2.7e-07
0.058
ENSG00000287729
0.04
0.02
0
-1000
0
1000
3.7e-07
0.044
LY6G6E
0.04
0.02
0
-1000
0
1000
4.4e-07
0.063
CCDC39-AS1
0.04
0.02
0
-1000
0
1000
5.2e-07
0.037
MCMDC2
0.04
0.02
0
-1000
0
1000
1.2e-06
0.052
ADAMTS9-AS1
0.04
0.02
0
-1000
0
1000
5.4e-07
0.029
FALEC
0.04
0.02
0
-1000
0
1000
2.7e-07
0.045
RPS12P26
0.04
0.02
0
-1000
0
1000
7.3e-07
0.043
LINC02249
0.04
0.02
0
-1000
0
1000
3.6e-07
0.038
SNX31
0.04
0.02
0
-1000
0
1000
5e-07
0.057
ENSG00000232386
0.04
0.02
0
-1000
0
1000
5.9e-07
0.033
TMEM63C
0.04
0.02
0
-1000
0
1000
4.6e-07
0.051
LTBP2
0.04
0.02
0
-1000
0
1000
4.9e-07
0.031
MCM8-AS1
0.04
0.02
0
-1000
0
1000
1.1e-06
0.047
SNORD14E
0.04
0.02
0
-1000
0
1000
7.4e-07
0.074
DYDC1
0.04
0.02
0
-1000
0
1000
5.1e-07
0.042
ENSG00000289122
0.04
0.02
0
-1000
0
1000
4.5e-07
0.04
SNORD11
0.04
0.02
0
-1000
0
1000
2.2e-07
0.21
ENSG00000239462
0.04
0.02
0
-1000
0
1000
4.8e-07
0.041
ENSG00000289043
0.04
0.02
0
-1000
0
1000
1.7e-06
0.054
RPL21P4
0.04
0.02
0
-1000
0
1000
5.1e-07
0.034
ZCCHC14-DT
0.04
0.02
0
-1000
0
1000
5.6e-07
0.047
ENSG00000234352
0.04
0.02
0
-1000
0
1000
4.5e-07
0.14
RPS13P3
0.04
0.02
0
-1000
0
1000
4.8e-07
0.082
PRKG1-AS1
0.04
0.02
0
-1000
0
1000
3.2e-07
0.061
NSMCE1-DT
0.04
0.02
0
-1000
0
1000
4.9e-07
0.031
ENSG00000272696
0.04
0.02
0
-1000
0
1000
4.2e-07
0.083
ENSG00000287050
0.04
0.02
0
-1000
0
1000
5.6e-07
0.056
ENSG00000289701
0.04
0.02
0
-1000
0
1000
5.4e-07
0.11
ENSG00000286872
0.04
0.02
0
-1000
0
1000
5.2e-07
0.15

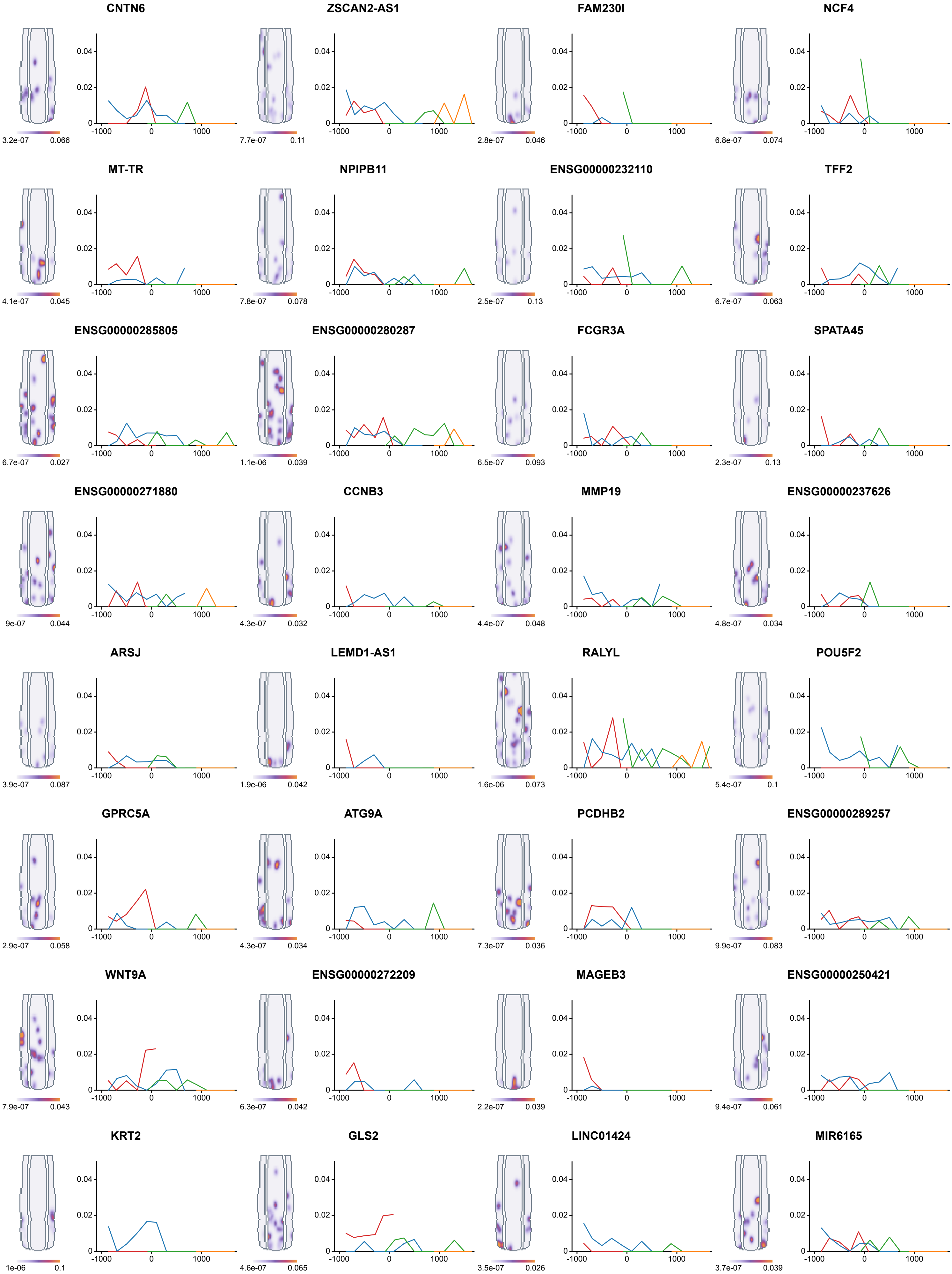

CNTN6
0.04
0.02
0
-1000 0 1000
3.2e-07 0.066
ZSCAN2-AS1
0.04
0.02
0
-1000 0 1000
7.7e-07 0.11
FAM230I
0.04
0.02
0
-1000 0 1000
2.8e-07 0.046
NCF4
0.04
0.02
0
-1000 0 1000
6.8e-07 0.074
MT-TR
0.04
0.02
0
-1000 0 1000
4.1e-07 0.045
NPIPB11
0.04
0.02
0
-1000 0 1000
7.8e-07 0.078
ENSG00000232110
0.04
0.02
0
-1000 0 1000
2.5e-07 0.13
TFF2
0.04
0.02
0
-1000 0 1000
6.7e-07 0.063
ENSG00000285805
0.04
0.02
0
-1000 0 1000
6.7e-07 0.027
ENSG00000280287
0.04
0.02
0
-1000 0 1000
1.1e-06 0.039
FCGR3A
0.04
0.02
0
-1000 0 1000
6.5e-07 0.093
SPATA45
0.04
0.02
0
-1000 0 1000
2.3e-07 0.13
ENSG00000271880
0.04
0.02
0
-1000 0 1000
9e-07 0.044
CCNB3
0.04
0.02
0
-1000 0 1000
4.3e-07 0.032
MMP19
0.04
0.02
0
-1000 0 1000
4.4e-07 0.048
ENSG00000237626
0.04
0.02
0
-1000 0 1000
4.8e-07 0.034
ARSJ
0.04
0.02
0
-1000 0 1000
3.9e-07 0.087
LEMD1-AS1
0.04
0.02
0
-1000 0 1000
1.9e-06 0.042
RALYL
0.04
0.02
0
-1000 0 1000
1.6e-06 0.073
POU5F2
0.04
0.02
0
-1000 0 1000
5.4e-07 0.1
GPRC5A
0.04
0.02
0
-1000 0 1000
2.9e-07 0.058
ATG9A
0.04
0.02
0
-1000 0 1000
4.3e-07 0.034
PCDHB2
0.04
0.02
0
-1000 0 1000
7.3e-07 0.036
ENSG00000289257
0.04
0.02
0
-1000 0 1000
9.9e-07 0.083
WNT9A
0.04
0.02
0
-1000 0 1000
7.9e-07 0.043
ENSG00000272209
0.04
0.02
0
-1000 0 1000
6.3e-07 0.042
MAGEB3
0.04
0.02
0
-1000 0 1000
2.2e-07 0.039
ENSG00000250421
0.04
0.02
0
-1000 0 1000
9.4e-07 0.061
KRT2
0.04
0.02
0
-1000 0 1000
1e-06 0.1
GLS2
0.04
0.02
0
-1000 0 1000
4.6e-07 0.065
LINC01424
0.04
0.02
0
-1000 0 1000
3.5e-07 0.026
MIR6165
0.04
0.02
0
-1000 0 1000
3.7e-07 0.039

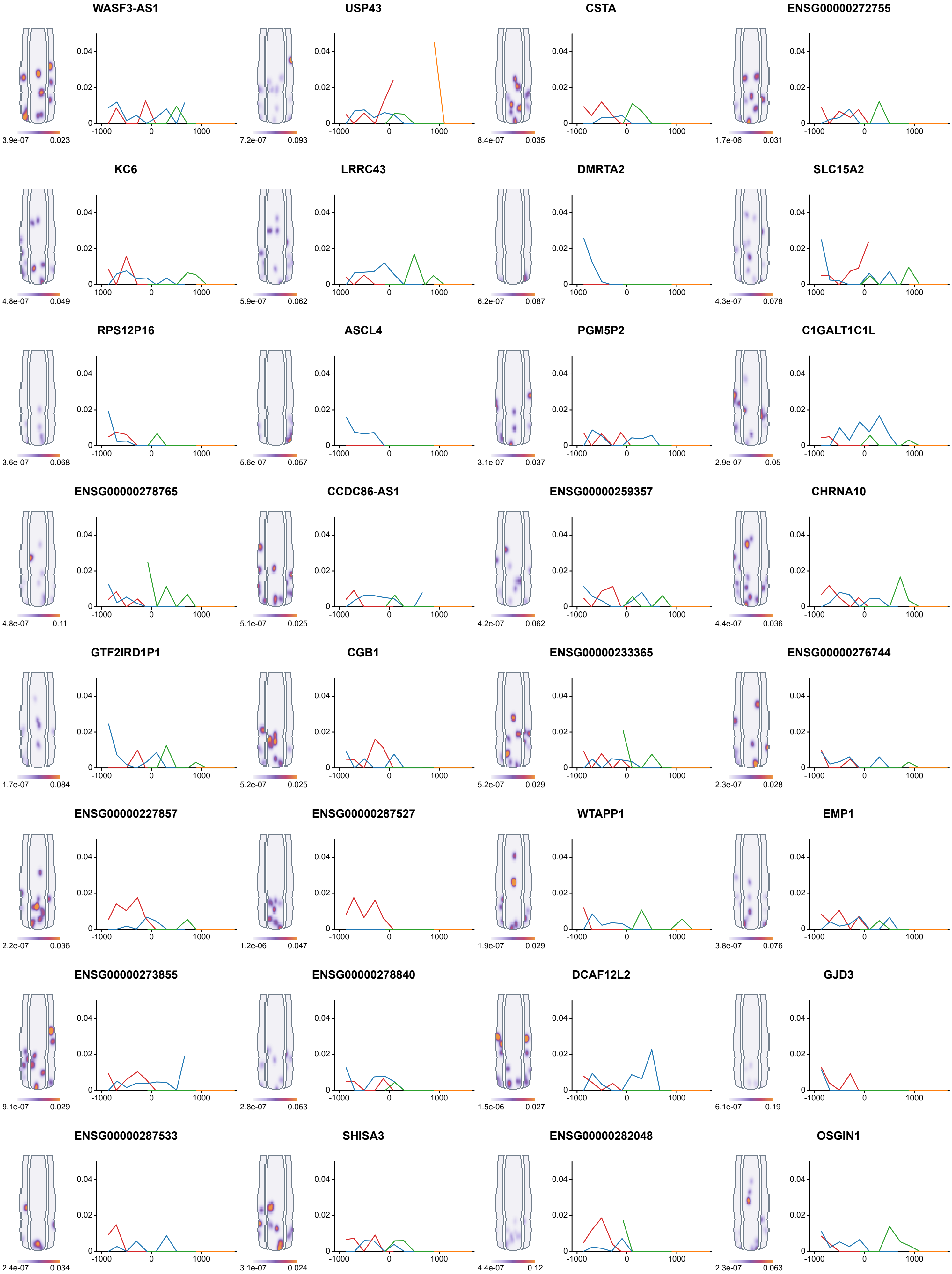

WASF3-AS1
0.04
0.02
0
-1000 0 1000
3.9e-07 0.023
USP43
0.04
0.02
0
-1000 0 1000
7.2e-07 0.093
CSTA
0.04
0.02
0
-1000 0 1000
8.4e-07 0.035
ENSG00000272755
0.04
0.02
0
-1000 0 1000
1.7e-06 0.031
KC6
0.04
0.02
0
-1000 0 1000
4.8e-07 0.049
LRRC43
0.04
0.02
0
-1000 0 1000
5.9e-07 0.062
DMRTA2
0.04
0.02
0
-1000 0 1000
6.2e-07 0.087
SLC15A2
0.04
0.02
0
-1000 0 1000
4.3e-07 0.078
RPS12P16
0.04
0.02
0
-1000 0 1000
3.6e-07 0.068
ASCL4
0.04
0.02
0
-1000 0 1000
5.6e-07 0.057
PGM5P2
0.04
0.02
0
-1000 0 1000
3.1e-07 0.037
C1GALT1C1L
0.04
0.02
0
-1000 0 1000
2.9e-07 0.05
ENSG00000278765
0.04
0.02
0
-1000 0 1000
4.8e-07 0.11
CCDC86-AS1
0.04
0.02
0
-1000 0 1000
5.1e-07 0.025
ENSG00000259357
0.04
0.02
0
-1000 0 1000
4.2e-07 0.062
CHRNA10
0.04
0.02
0
-1000 0 1000
4.4e-07 0.036
GTF2IRD1P1
0.04
0.02
0
-1000 0 1000
1.7e-07 0.084
CGB1
0.04
0.02
0
-1000 0 1000
5.2e-07 0.025
ENSG00000233365
0.04
0.02
0
-1000 0 1000
5.2e-07 0.029
ENSG00000276744
0.04
0.02
0
-1000 0 1000
2.3e-07 0.028
ENSG00000227857
0.04
0.02
0
-1000 0 1000
2.2e-07 0.036
ENSG00000287527
0.04
0.02
0
-1000 0 1000
1.2e-06 0.047
WTAPP1
0.04
0.02
0
-1000 0 1000
1.9e-07 0.029
EMP1
0.04
0.02
0
-1000 0 1000
3.8e-07 0.076
ENSG00000273855
0.04
0.02
0
-1000 0 1000
9.1e-07 0.029
ENSG00000278840
0.04
0.02
0
-1000 0 1000
2.8e-07 0.063
DCAF12L2
0.04
0.02
0
-1000 0 1000
1.5e-06 0.027
GJD3
0.04
0.02
0
-1000 0 1000
6.1e-07 0.19
ENSG00000287533
0.04
0.02
0
-1000 0 1000
2.4e-07 0.034
SHISA3
0.04
0.02
0
-1000 0 1000
3.1e-07 0.024
ENSG00000282048
0.04
0.02
0
-1000 0 1000
4.4e-07 0.12
OSGIN1
0.04
0.02
0
-1000 0 1000
2.3e-07 0.063

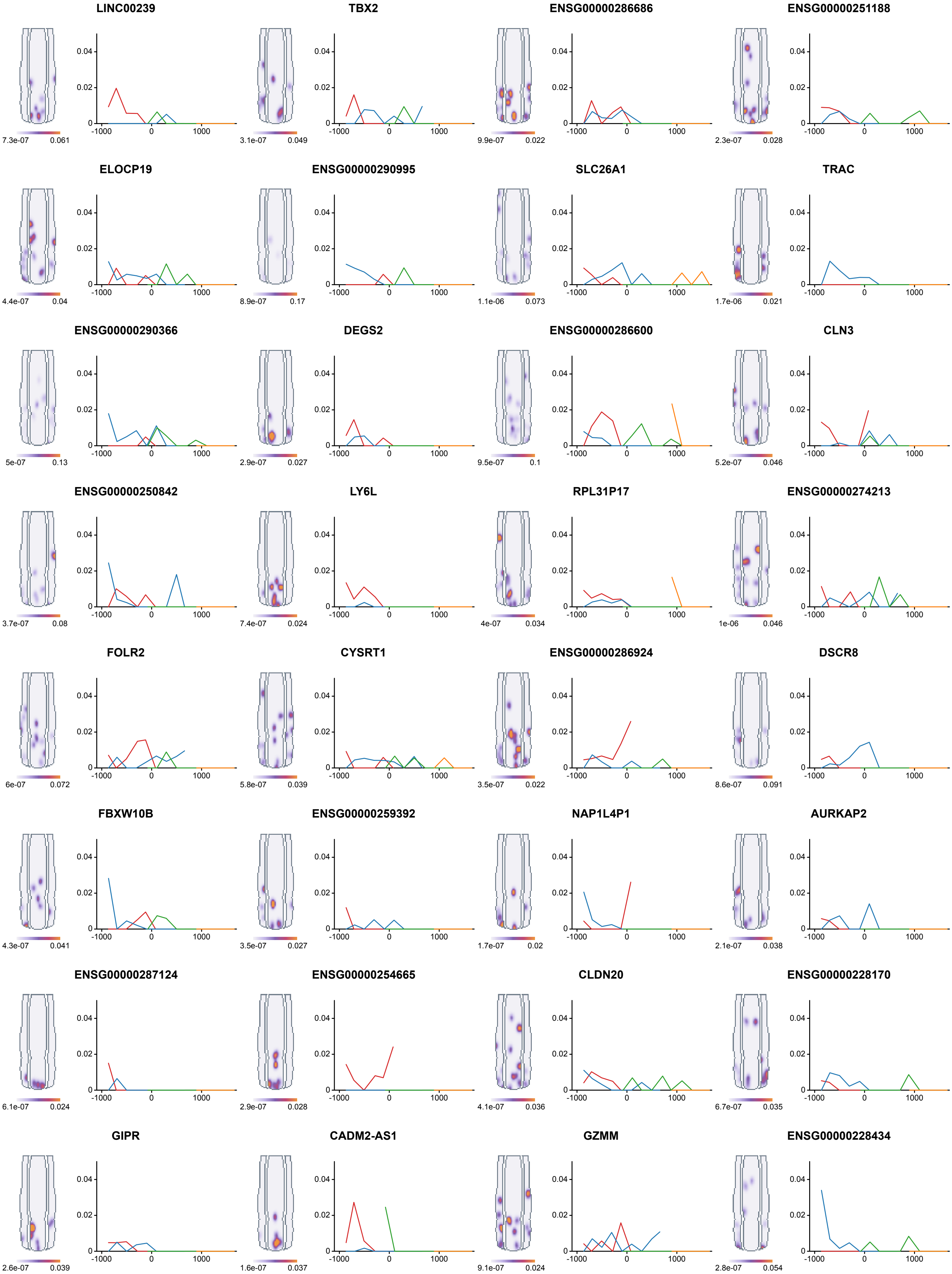

LINC00239
0.04
0.02
0
-1000 0 1000
7.3e-07 0.061
TBX2
0.04
0.02
0
-1000 0 1000
3.1e-07 0.049
ENSG00000286686
0.04
0.02
0
-1000 0 1000
9.9e-07 0.022
ENSG00000251188
0.04
0.02
0
-1000 0 1000
2.3e-07 0.028
ELOCP19
0.04
0.02
0
-1000 0 1000
4.4e-07 0.04
ENSG00000290995
0.04
0.02
0
-1000 0 1000
8.9e-07 0.17
SLC26A1
0.04
0.02
0
-1000 0 1000
1.1e-06 0.073
TRAC
0.04
0.02
0
-1000 0 1000
1.7e-06 0.021
ENSG00000290366
0.04
0.02
0
-1000 0 1000
5e-07 0.13
DEGS2
0.04
0.02
0
-1000 0 1000
2.9e-07 0.027
ENSG00000286600
0.04
0.02
0
-1000 0 1000
9.5e-07 0.1
CLN3
0.04
0.02
0
-1000 0 1000
5.2e-07 0.046
ENSG00000250842
0.04
0.02
0
-1000 0 1000
3.7e-07 0.08
LY6L
0.04
0.02
0
-1000 0 1000
7.4e-07 0.024
RPL31P17
0.04
0.02
0
-1000 0 1000
4e-07 0.034
ENSG00000274213
0.04
0.02
0
-1000 0 1000
1e-06 0.046
FOLR2
0.04
0.02
0
-1000 0 1000
6e-07 0.072
CYSRT1
0.04
0.02
0
-1000 0 1000
5.8e-07 0.039
ENSG00000286924
0.04
0.02
0
-1000 0 1000
3.5e-07 0.022
DSCR8
0.04
0.02
0
-1000 0 1000
8.6e-07 0.091
FBXW10B
0.04
0.02
0
-1000 0 1000
4.3e-07 0.041
ENSG00000259392
0.04
0.02
0
-1000 0 1000
3.5e-07 0.027
NAP1L4P1
0.04
0.02
0
-1000 0 1000
1.7e-07 0.02
AURKAP2
0.04
0.02
0
-1000 0 1000
2.1e-07 0.038
ENSG00000287124
0.04
0.02
0
-1000 0 1000
6.1e-07 0.024
ENSG00000254665
0.04
0.02
0
-1000 0 1000
2.9e-07 0.028
CLDN20
0.04
0.02
0
-1000 0 1000
4.1e-07 0.036
ENSG00000228170
0.04
0.02
0
-1000 0 1000
6.7e-07 0.035
GIPR
0.04
0.02
0
-1000 0 1000
2.6e-07 0.039
CADM2-AS1
0.04
0.02
0
-1000 0 1000
1.6e-07 0.037
GZMM
0.04
0.02
0
-1000 0 1000
9.1e-07 0.024
ENSG00000228434
0.04
0.02
0
-1000 0 1000
2.8e-07 0.054

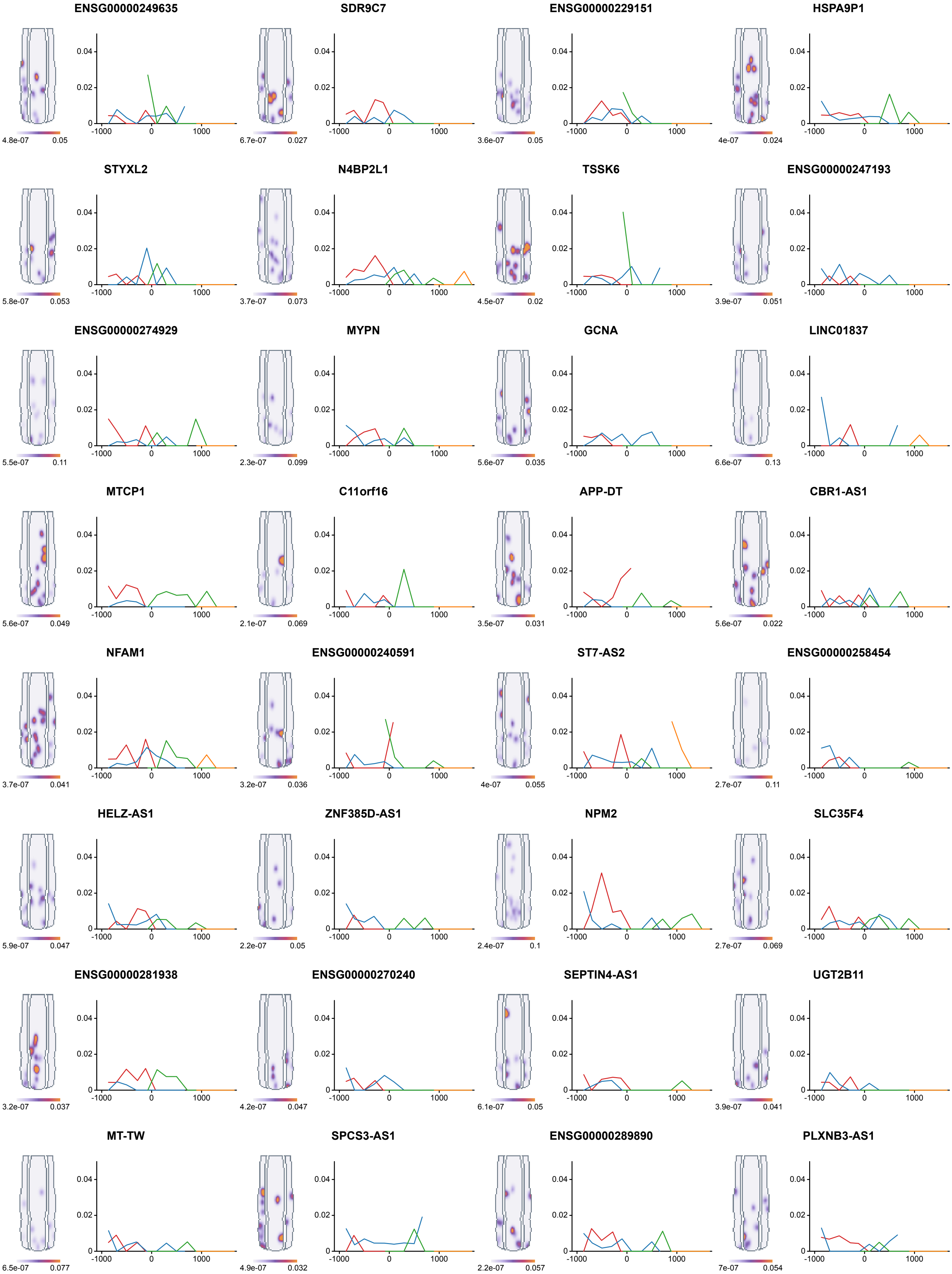

ENSG00000249635
0.04
0.02
0
-1000 0 1000
4.8e-07 0.05
SDR9C7
0.04
0.02
0
-1000 0 1000
6.7e-07 0.027
ENSG00000229151
0.04
0.02
0
-1000 0 1000
3.6e-07 0.05
HSPA9P1
0.04
0.02
0
-1000 0 1000
4e-07 0.024
STYXL2
0.04
0.02
0
-1000 0 1000
5.8e-07 0.053
N4BP2L1
0.04
0.02
0
-1000 0 1000
3.7e-07 0.073
TSSK6
0.04
0.02
0
-1000 0 1000
4.5e-07 0.02
ENSG00000247193
0.04
0.02
0
-1000 0 1000
3.9e-07 0.051
ENSG00000274929
0.04
0.02
0
-1000 0 1000
5.5e-07 0.11
MYPN
0.04
0.02
0
-1000 0 1000
2.3e-07 0.099
GCNA
0.04
0.02
0
-1000 0 1000
5.6e-07 0.035
LINC01837
0.04
0.02
0
-1000 0 1000
6.6e-07 0.13
MTCP1
0.04
0.02
0
-1000 0 1000
5.6e-07 0.049
C11orf16
0.04
0.02
0
-1000 0 1000
2.1e-07 0.069
APP-DT
0.04
0.02
0
-1000 0 1000
3.5e-07 0.031
CBR1-AS1
0.04
0.02
0
-1000 0 1000
5.6e-07 0.022
NFAM1
0.04
0.02
0
-1000 0 1000
3.7e-07 0.041
ENSG00000240591
0.04
0.02
0
-1000 0 1000
3.2e-07 0.036
ST7-AS2
0.04
0.02
0
-1000 0 1000
4e-07 0.055
ENSG00000258454
0.04
0.02
0
-1000 0 1000
2.7e-07 0.11
HELZ-AS1
0.04
0.02
0
-1000 0 1000
5.9e-07 0.047
ZNF385D-AS1
0.04
0.02
0
-1000 0 1000
2.2e-07 0.05
NPM2
0.04
0.02
0
-1000 0 1000
2.4e-07 0.1
SLC35F4
0.04
0.02
0
-1000 0 1000
2.7e-07 0.069
ENSG00000281938
0.04
0.02
0
-1000 0 1000
3.2e-07 0.037
ENSG00000270240
0.04
0.02
0
-1000 0 1000
4.2e-07 0.047
SEPTIN4-AS1
0.04
0.02
0
-1000 0 1000
6.1e-07 0.05
UGT2B11
0.04
0.02
0
-1000 0 1000
3.9e-07 0.041
MT-TW
0.04
0.02
0
-1000 0 1000
6.5e-07 0.077
SPCS3-AS1
0.04
0.02
0
-1000 0 1000
4.9e-07 0.032
ENSG00000289890
0.04
0.02
0
-1000 0 1000
2.2e-07 0.057
PLXNB3-AS1
0.04
0.02
0
-1000 0 1000
7e-07 0.054

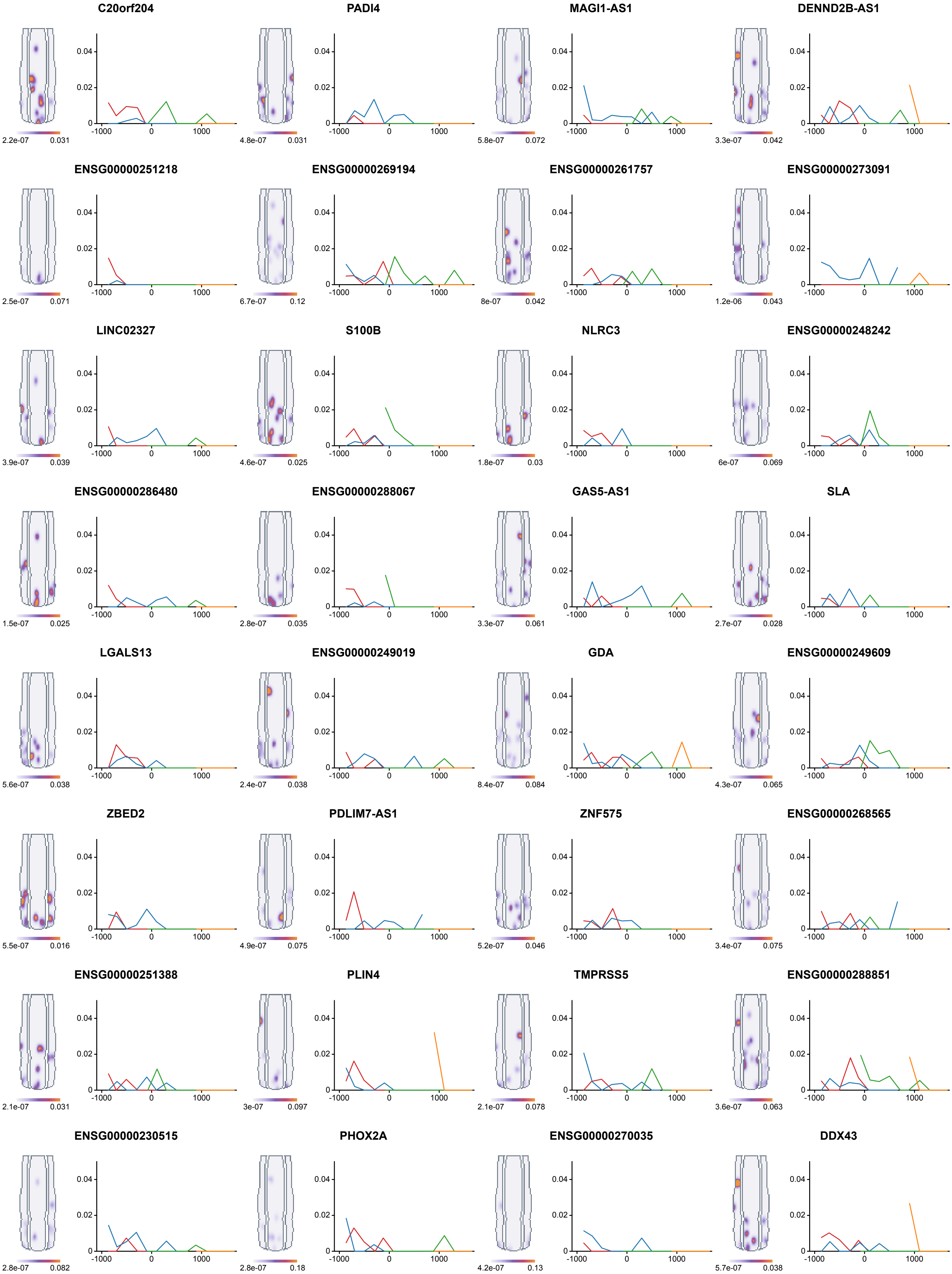

C20orf204
0.04
0.02
0
-1000 0 1000
2.2e-07 0.031

PADI4
0.04
0.02
0
-1000 0 1000
4.8e-07 0.031

MAGI1-AS1
0.04
0.02
0
-1000 0 1000
5.8e-07 0.072

DENND2B-AS1
0.04
0.02
0
-1000 0 1000
3.3e-07 0.042

ENSG00000251218
0.04
0.02
0
-1000 0 1000
2.5e-07 0.071

ENSG00000269194
0.04
0.02
0
-1000 0 1000
6.7e-07 0.12

ENSG00000261757
0.04
0.02
0
-1000 0 1000
8e-07 0.042

ENSG00000273091
0.04
0.02
0
-1000 0 1000
1.2e-06 0.043

LINC02327
0.04
0.02
0
-1000 0 1000
3.9e-07 0.039

S100B
0.04
0.02
0
-1000 0 1000
4.6e-07 0.025

NLRC3
0.04
0.02
0
-1000 0 1000
1.8e-07 0.03

ENSG00000248242
0.04
0.02
0
-1000 0 1000
6e-07 0.069

ENSG00000286480
0.04
0.02
0
-1000 0 1000
1.5e-07 0.025

ENSG00000288067
0.04
0.02
0
-1000 0 1000
2.8e-07 0.035

GAS5-AS1
0.04
0.02
0
-1000 0 1000
3.3e-07 0.061

SLA
0.04
0.02
0
-1000 0 1000
2.7e-07 0.028

LGALS13
0.04
0.02
0
-1000 0 1000
5.6e-07 0.038

ENSG00000249019
0.04
0.02
0
-1000 0 1000
2.4e-07 0.038

GDA
0.04
0.02
0
-1000 0 1000
8.4e-07 0.084

ENSG00000249609
0.04
0.02
0
-1000 0 1000
4.3e-07 0.065

ZBED2
0.04
0.02
0
-1000 0 1000
5.5e-07 0.016

PDLIM7-AS1
0.04
0.02
0
-1000 0 1000
4.9e-07 0.075

ZNF575
0.04
0.02
0
-1000 0 1000
5.2e-07 0.046

ENSG00000268565
0.04
0.02
0
-1000 0 1000
3.4e-07 0.075

ENSG00000251388
0.04
0.02
0
-1000 0 1000
2.1e-07 0.031

PLIN4
0.04
0.02
0
-1000 0 1000
3e-07 0.097

TMPRSS5
0.04
0.02
0
-1000 0 1000
2.1e-07 0.078

ENSG00000288851
0.04
0.02
0
-1000 0 1000
3.6e-07 0.063

ENSG00000230515
0.04
0.02
0
-1000 0 1000
2.8e-07 0.082

PHOX2A
0.04
0.02
0
-1000 0 1000
2.8e-07 0.18

ENSG00000270035
0.04
0.02
0
-1000 0 1000
4.2e-07 0.13

DDX43
0.04
0.02
0
-1000 0 1000
5.7e-07 0.038

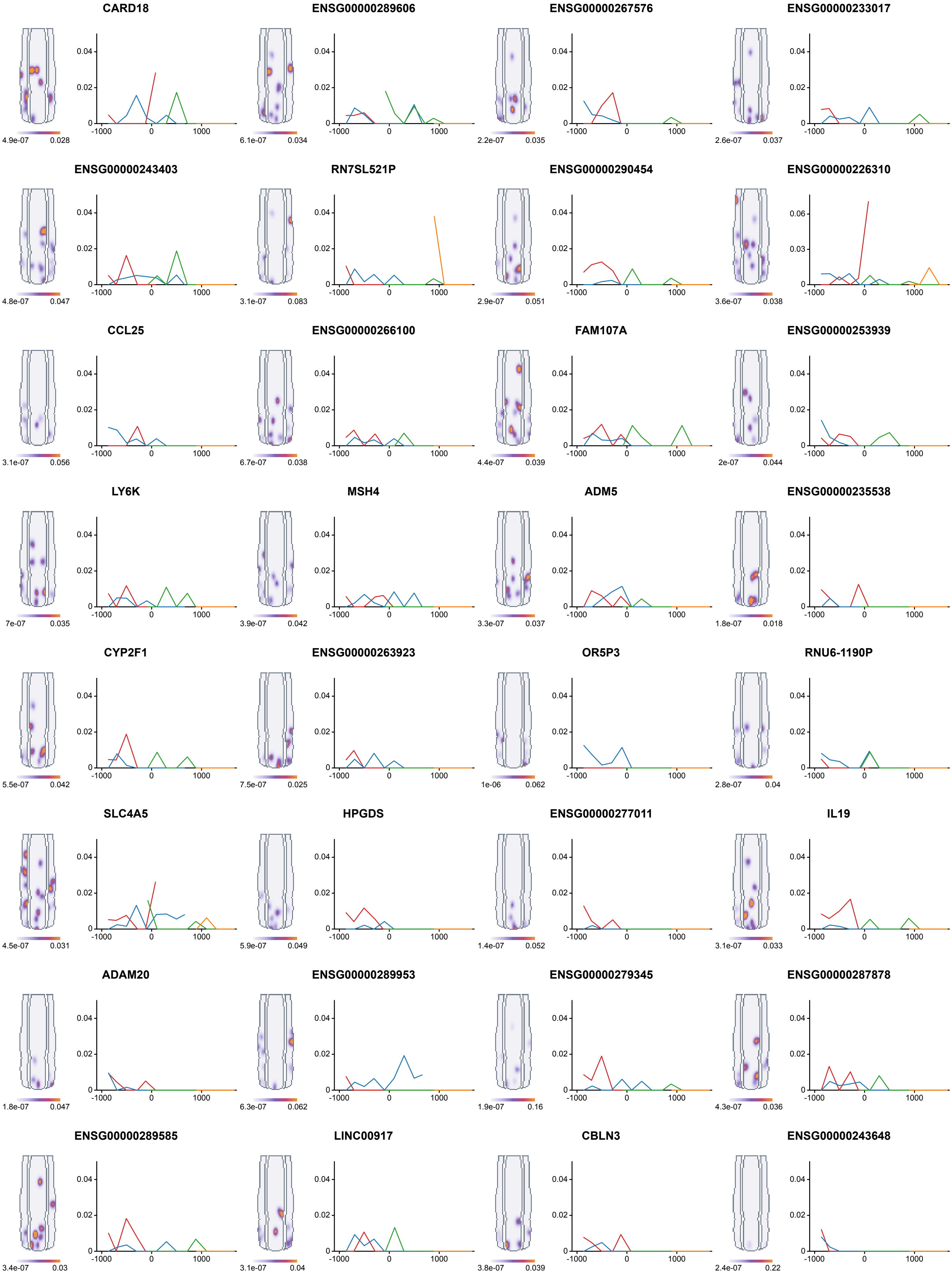

CARD18
0.04 0.02 0
-1000 0 1000
4.9e-07 0.028
ENSG00000289606
0.04 0.02 0
-1000 0 1000
6.1e-07 0.034
ENSG00000267576
0.04 0.02 0
-1000 0 1000
2.2e-07 0.035
ENSG00000233017
0.04 0.02 0
-1000 0 1000
2.6e-07 0.037
ENSG00000243403
0.04 0.02 0
-1000 0 1000
4.8e-07 0.047
RN7SL521P
0.04 0.02 0
-1000 0 1000
3.1e-07 0.083
ENSG00000290454
0.04 0.02 0
-1000 0 1000
2.9e-07 0.051
ENSG00000226310
0.06 0.03 0
-1000 0 1000
3.6e-07 0.038
CCL25
0.04 0.02 0
-1000 0 1000
3.1e-07 0.056
ENSG00000266100
0.04 0.02 0
-1000 0 1000
6.7e-07 0.038
FAM107A
0.04 0.02 0
-1000 0 1000
4.4e-07 0.039
ENSG00000253939
0.04 0.02 0
-1000 0 1000
2e-07 0.044
LY6K
0.04 0.02 0
-1000 0 1000
7e-07 0.035
MSH4
0.04 0.02 0
-1000 0 1000
3.9e-07 0.042
ADM5
0.04 0.02 0
-1000 0 1000
3.3e-07 0.037
ENSG00000235538
0.04 0.02 0
-1000 0 1000
1.8e-07 0.018
CYP2F1
0.04 0.02 0
-1000 0 1000
5.5e-07 0.042
ENSG00000263923
0.04 0.02 0
-1000 0 1000
7.5e-07 0.025
OR5P3
0.04 0.02 0
-1000 0 1000
1e-06 0.062
RNU6-1190P
0.04 0.02 0
-1000 0 1000
2.8e-07 0.04
SLC4A5
0.04 0.02 0
-1000 0 1000
4.5e-07 0.031
HPGDS
0.04 0.02 0
-1000 0 1000
5.9e-07 0.049
ENSG00000277011
0.04 0.02 0
-1000 0 1000
1.4e-07 0.052
IL19
0.04 0.02 0
-1000 0 1000
3.1e-07 0.033
ADAM20
0.04 0.02 0
-1000 0 1000
1.8e-07 0.047
ENSG00000289953
0.04 0.02 0
-1000 0 1000
6.3e-07 0.062
ENSG00000279345
0.04 0.02 0
-1000 0 1000
1.9e-07 0.16
ENSG00000287878
0.04 0.02 0
-1000 0 1000
4.3e-07 0.036
ENSG00000289585
0.04 0.02 0
-1000 0 1000
3.4e-07 0.03
LINC00917
0.04 0.02 0
-1000 0 1000
3.1e-07 0.04
CBLN3
0.04 0.02 0
-1000 0 1000
3.8e-07 0.039
ENSG00000243648
0.04 0.02 0
-1000 0 1000
2.4e-07 0.22

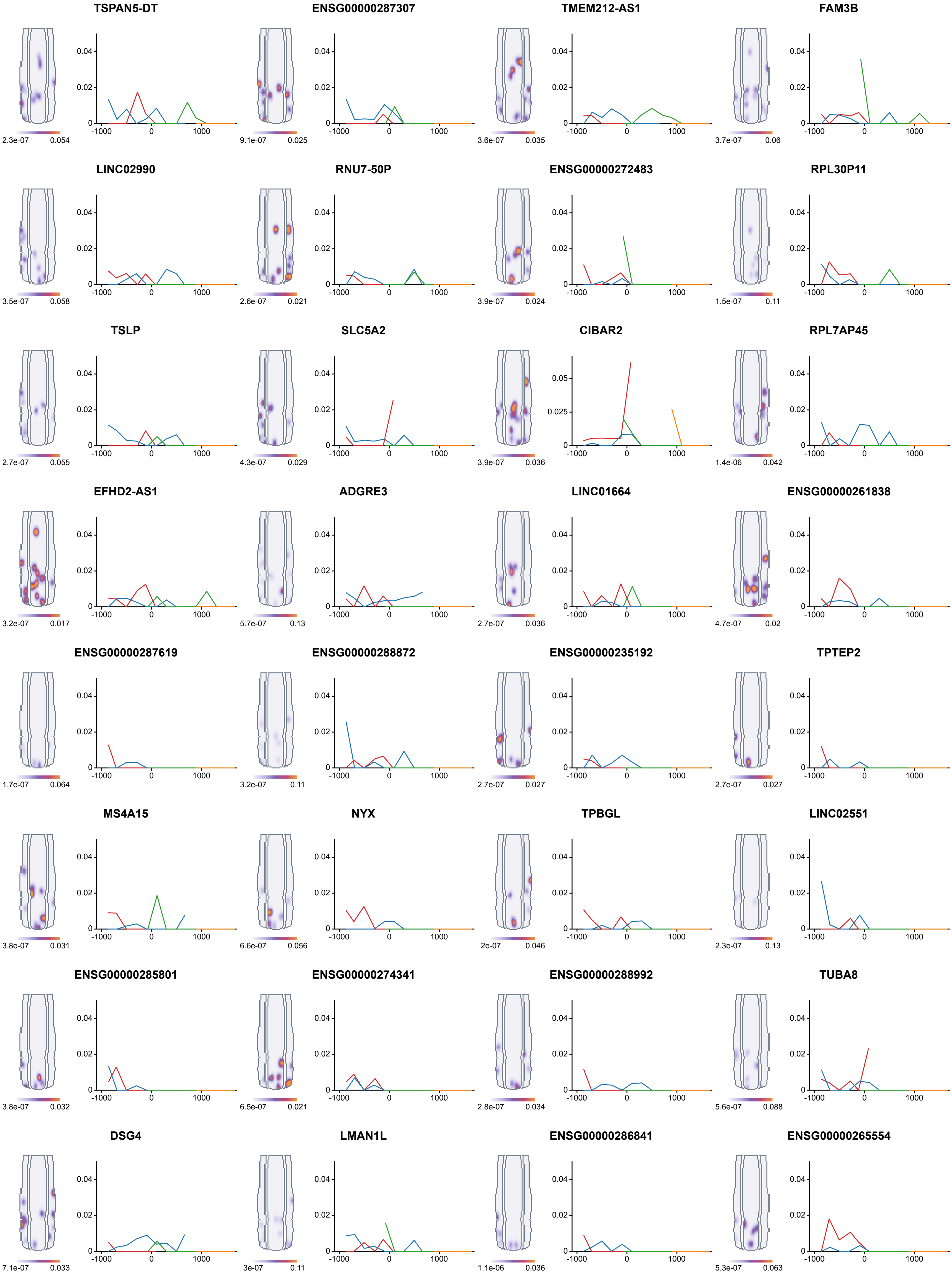

TSPAN5-DT
0.04
0.02
0
-1000 0 1000
2.3e-07 0.054
ENSG00000287307
0.04
0.02
0
-1000 0 1000
9.1e-07 0.025
TMEM212-AS1
0.04
0.02
0
-1000 0 1000
3.6e-07 0.035
FAM3B
0.04
0.02
0
-1000 0 1000
3.7e-07 0.06
LINC02990
0.04
0.02
0
-1000 0 1000
3.5e-07 0.058
RNU7-50P
0.04
0.02
0
-1000 0 1000
2.6e-07 0.021
ENSG00000272483
0.04
0.02
0
-1000 0 1000
3.9e-07 0.024
RPL30P11
0.04
0.02
0
-1000 0 1000
1.5e-07 0.11
TSLP
0.04
0.02
0
-1000 0 1000
2.7e-07 0.055
SLC5A2
0.04
0.02
0
-1000 0 1000
4.3e-07 0.029
CIBAR2
0.05
0.025
0
-1000 0 1000
3.9e-07 0.036
RPL7AP45
0.04
0.02
0
-1000 0 1000
1.4e-06 0.042
EFHD2-AS1
0.04
0.02
0
-1000 0 1000
3.2e-07 0.017
ADGRE3
0.04
0.02
0
-1000 0 1000
5.7e-07 0.13
LINC01664
0.04
0.02
0
-1000 0 1000
2.7e-07 0.036
ENSG00000261838
0.04
0.02
0
-1000 0 1000
4.7e-07 0.02
ENSG00000287619
0.04
0.02
0
-1000 0 1000
1.7e-07 0.064
ENSG00000288872
0.04
0.02
0
-1000 0 1000
3.2e-07 0.11
ENSG00000235192
0.04
0.02
0
-1000 0 1000
2.7e-07 0.027
TPTEP2
0.04
0.02
0
-1000 0 1000
2.7e-07 0.027
MS4A15
0.04
0.02
0
-1000 0 1000
3.8e-07 0.031
NYX
0.04
0.02
0
-1000 0 1000
6.6e-07 0.056
TPBGL
0.04
0.02
0
-1000 0 1000
2e-07 0.046
LINC02551
0.04
0.02
0
-1000 0 1000
2.3e-07 0.13
ENSG00000285801
0.04
0.02
0
-1000 0 1000
3.8e-07 0.032
ENSG00000274341
0.04
0.02
0
-1000 0 1000
6.5e-07 0.021
ENSG00000288992
0.04
0.02
0
-1000 0 1000
2.8e-07 0.034
TUBA8
0.04
0.02
0
-1000 0 1000
5.6e-07 0.088
DSG4
0.04
0.02
0
-1000 0 1000
7.1e-07 0.033
LMAN1L
0.04
0.02
0
-1000 0 1000
3e-07 0.11
ENSG00000286841
0.04
0.02
0
-1000 0 1000
1.1e-06 0.036
ENSG00000265554
0.04
0.02
0
-1000 0 1000
5.3e-07 0.063

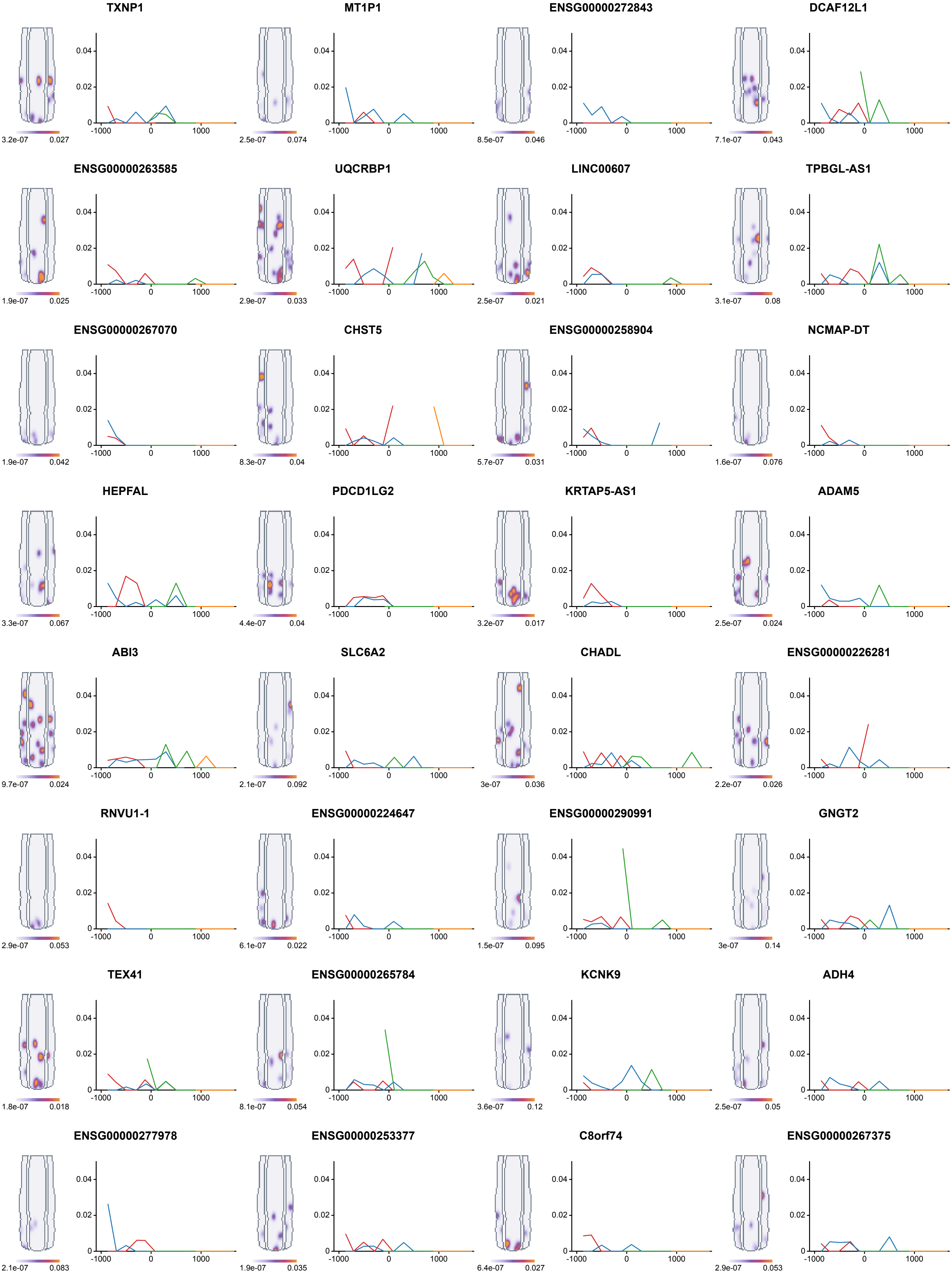

TXNP1
0.04
0.02
0
-1000 0 1000
3.2e-07 0.027
MT1P1
0.04
0.02
0
-1000 0 1000
2.5e-07 0.074
ENSG00000272843
0.04
0.02
0
-1000 0 1000
8.5e-07 0.046
DCAF12L1
0.04
0.02
0
-1000 0 1000
7.1e-07 0.043
ENSG00000263585
0.04
0.02
0
-1000 0 1000
1.9e-07 0.025
UQCRBP1
0.04
0.02
0
-1000 0 1000
2.9e-07 0.033
LINC00607
0.04
0.02
0
-1000 0 1000
2.5e-07 0.021
TPBGL-AS1
0.04
0.02
0
-1000 0 1000
3.1e-07 0.08
ENSG00000267070
0.04
0.02
0
-1000 0 1000
1.9e-07 0.042
CHST5
0.04
0.02
0
-1000 0 1000
8.3e-07 0.04
ENSG00000258904
0.04
0.02
0
-1000 0 1000
5.7e-07 0.031
NCMAP-DT
0.04
0.02
0
-1000 0 1000
1.6e-07 0.076
HEPFAL
0.04
0.02
0
-1000 0 1000
3.3e-07 0.067
PDCD1LG2
0.04
0.02
0
-1000 0 1000
4.4e-07 0.04
KRTAP5-AS1
0.04
0.02
0
-1000 0 1000
3.2e-07 0.017
ADAM5
0.04
0.02
0
-1000 0 1000
2.5e-07 0.024
ABI3
0.04
0.02
0
-1000 0 1000
9.7e-07 0.024
SLC6A2
0.04
0.02
0
-1000 0 1000
2.1e-07 0.092
CHADL
0.04
0.02
0
-1000 0 1000
3e-07 0.036
ENSG00000226281
0.04
0.02
0
-1000 0 1000
2.2e-07 0.026
RNVU1-1
0.04
0.02
0
-1000 0 1000
2.9e-07 0.053
ENSG00000224647
0.04
0.02
0
-1000 0 1000
6.1e-07 0.022
ENSG00000290991
0.04
0.02
0
-1000 0 1000
1.5e-07 0.095
GNGT2
0.04
0.02
0
-1000 0 1000
3e-07 0.14
TEX41
0.04
0.02
0
-1000 0 1000
1.8e-07 0.018
ENSG00000265784
0.04
0.02
0
-1000 0 1000
8.1e-07 0.054
KCNK9
0.04
0.02
0
-1000 0 1000
3.6e-07 0.12
ADH4
0.04
0.02
0
-1000 0 1000
2.5e-07 0.05
ENSG00000277978
0.04
0.02
0
-1000 0 1000
2.1e-07 0.083
ENSG00000253377
0.04
0.02
0
-1000 0 1000
1.9e-07 0.035
C8orf74
0.04
0.02
0
-1000 0 1000
6.4e-07 0.027
ENSG00000267375
0.04
0.02
0
-1000 0 1000
2.9e-07 0.053

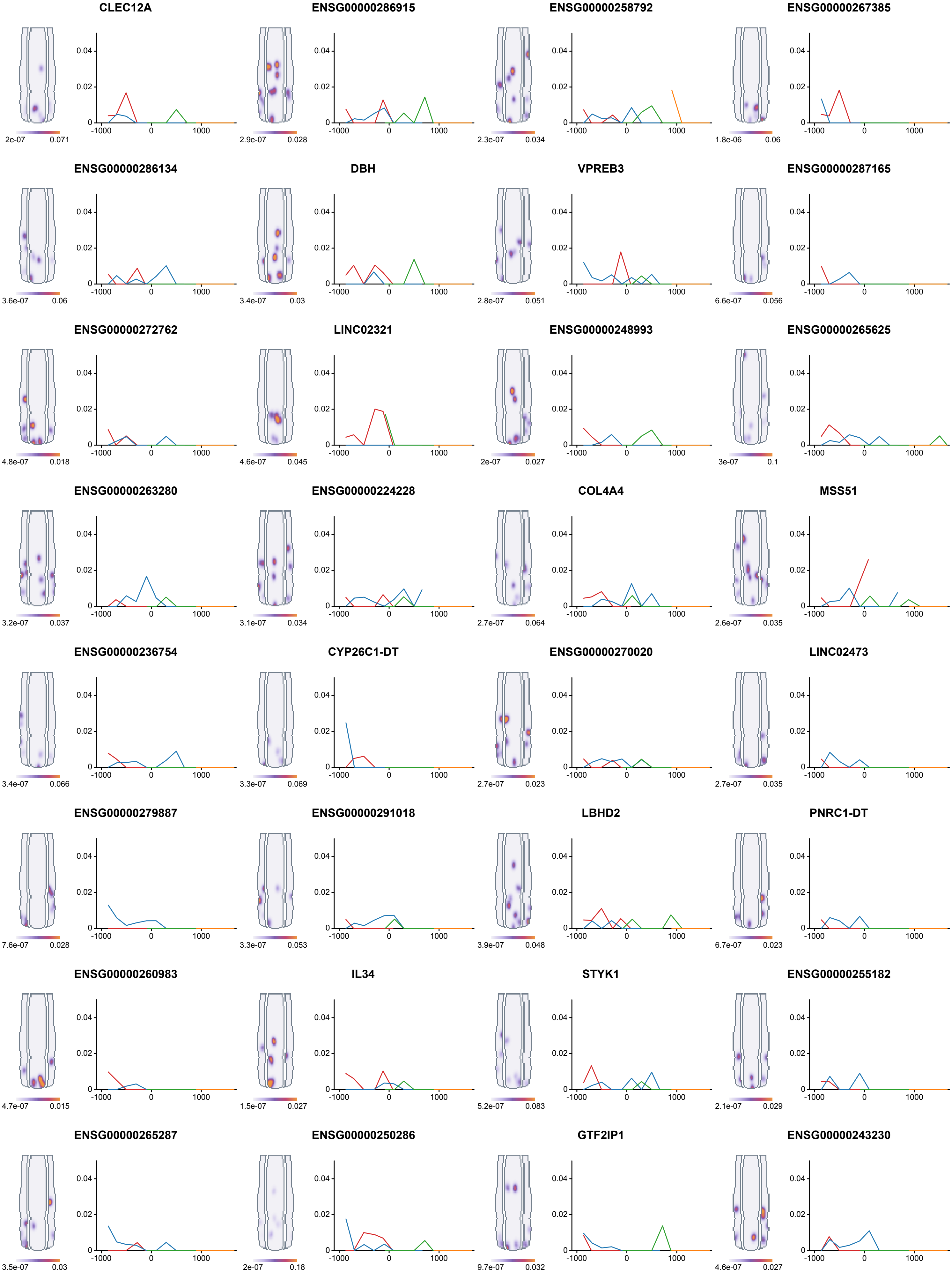

CLEC12A
0.04
0.02
0
-1000 0 1000
2e-07 0.071
ENSG00000286915
0.04
0.02
0
-1000 0 1000
2.9e-07 0.028
ENSG00000258792
0.04
0.02
0
-1000 0 1000
2.3e-07 0.034
ENSG00000267385
0.04
0.02
0
-1000 0 1000
1.8e-06 0.06
ENSG00000286134
0.04
0.02
0
-1000 0 1000
3.6e-07 0.06
DBH
0.04
0.02
0
-1000 0 1000
3.4e-07 0.03
VPREB3
0.04
0.02
0
-1000 0 1000
2.8e-07 0.051
ENSG00000287165
0.04
0.02
0
-1000 0 1000
6.6e-07 0.056
ENSG00000272762
0.04
0.02
0
-1000 0 1000
4.8e-07 0.018
LINC02321
0.04
0.02
0
-1000 0 1000
4.6e-07 0.045
ENSG00000248993
0.04
0.02
0
-1000 0 1000
2e-07 0.027
ENSG00000265625
0.04
0.02
0
-1000 0 1000
3e-07 0.1
ENSG00000263280
0.04
0.02
0
-1000 0 1000
3.2e-07 0.037
ENSG00000224228
0.04
0.02
0
-1000 0 1000
3.1e-07 0.034
COL4A4
0.04
0.02
0
-1000 0 1000
2.7e-07 0.064
MSS51
0.04
0.02
0
-1000 0 1000
2.6e-07 0.035
ENSG00000236754
0.04
0.02
0
-1000 0 1000
3.4e-07 0.066
CYP26C1-DT
0.04
0.02
0
-1000 0 1000
3.3e-07 0.069
ENSG00000270020
0.04
0.02
0
-1000 0 1000
2.7e-07 0.023
LINC02473
0.04
0.02
0
-1000 0 1000
2.7e-07 0.035
ENSG00000279887
0.04
0.02
0
-1000 0 1000
7.6e-07 0.028
ENSG00000291018
0.04
0.02
0
-1000 0 1000
3.3e-07 0.053
LBHD2
0.04
0.02
0
-1000 0 1000
3.9e-07 0.048
PNRC1-DT
0.04
0.02
0
-1000 0 1000
6.7e-07 0.023
ENSG00000260983
0.04
0.02
0
-1000 0 1000
4.7e-07 0.015
IL34
0.04
0.02
0
-1000 0 1000
1.5e-07 0.027
STYK1
0.04
0.02
0
-1000 0 1000
5.2e-07 0.083
ENSG00000255182
0.04
0.02
0
-1000 0 1000
2.1e-07 0.029
ENSG00000265287
0.04
0.02
0
-1000 0 1000
3.5e-07 0.03
ENSG00000250286
0.04
0.02
0
-1000 0 1000
2e-07 0.18
GTF2IP1
0.04
0.02
0
-1000 0 1000
9.7e-07 0.032
ENSG00000243230
0.04
0.02
0
-1000 0 1000
4.6e-07 0.027

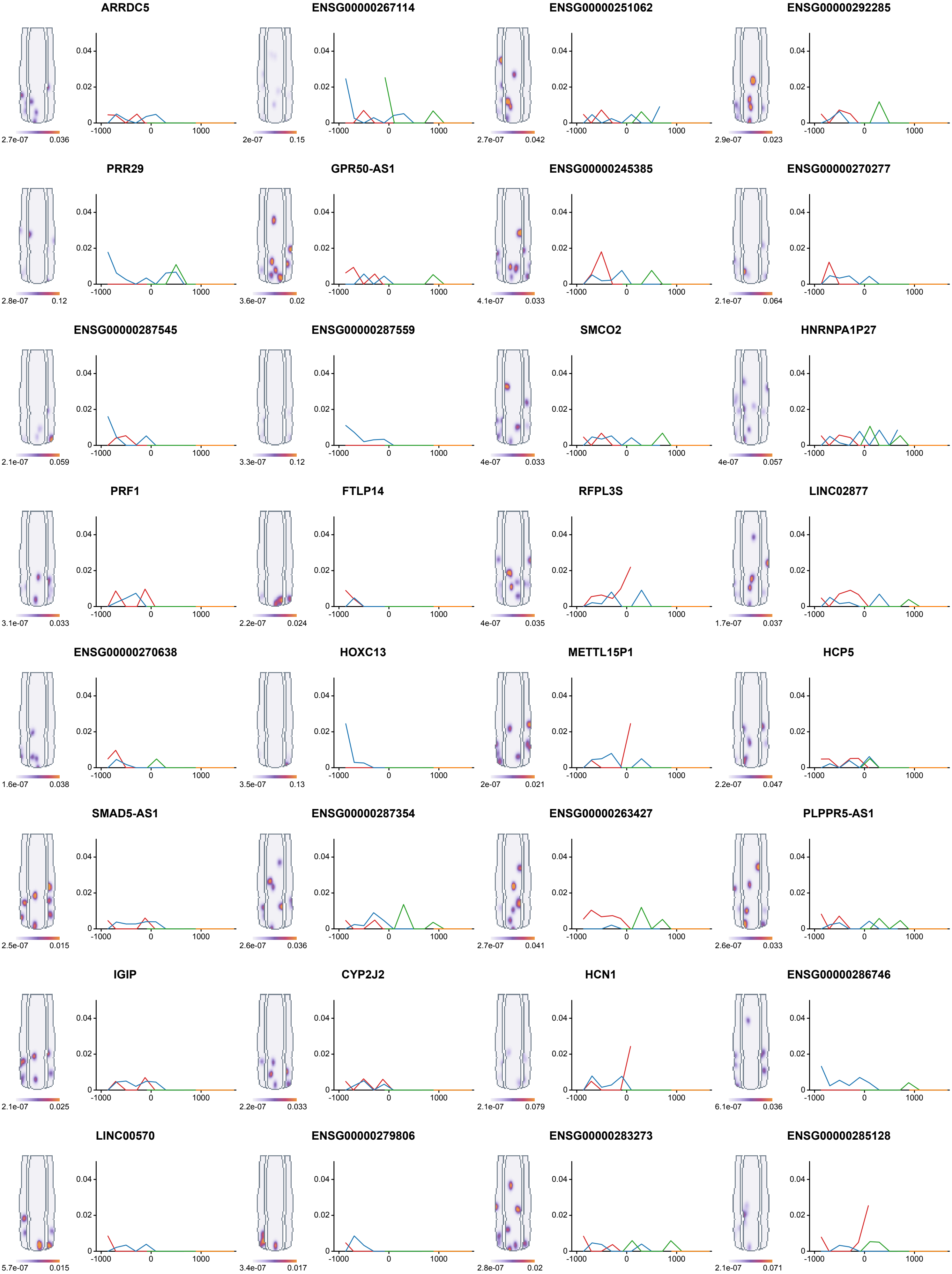

ARRDC5
0.04
0.02
0
-1000 0 1000
2.7e-07 0.036

ENSG00000267114
0.04
0.02
0
-1000 0 1000
2e-07 0.15

ENSG00000251062
0.04
0.02
0
-1000 0 1000
2.7e-07 0.042

ENSG00000292285
0.04
0.02
0
-1000 0 1000
2.9e-07 0.023

PRR29
0.04
0.02
0
-1000 0 1000
2.8e-07 0.12

GPR50-AS1
0.04
0.02
0
-1000 0 1000
3.6e-07 0.02

ENSG00000245385
0.04
0.02
0
-1000 0 1000
4.1e-07 0.033

ENSG00000270277
0.04
0.02
0
-1000 0 1000
2.1e-07 0.064

ENSG00000287545
0.04
0.02
0
-1000 0 1000
2.1e-07 0.059

ENSG00000287559
0.04
0.02
0
-1000 0 1000
3.3e-07 0.12

SMCO2
0.04
0.02
0
-1000 0 1000
4e-07 0.033

HNRNPA1P27
0.04
0.02
0
-1000 0 1000
4e-07 0.057

PRF1
0.04
0.02
0
-1000 0 1000
3.1e-07 0.033

FTLP14
0.04
0.02
0
-1000 0 1000
2.2e-07 0.024

RFPL3S
0.04
0.02
0
-1000 0 1000
4e-07 0.035

LINC02877
0.04
0.02
0
-1000 0 1000
1.7e-07 0.037

ENSG00000270638
0.04
0.02
0
-1000 0 1000
1.6e-07 0.038

HOXC13
0.04
0.02
0
-1000 0 1000
3.5e-07 0.13

METTL15P1
0.04
0.02
0
-1000 0 1000
2e-07 0.021

HCP5
0.04
0.02
0
-1000 0 1000
2.2e-07 0.047

SMAD5-AS1
0.04
0.02
0
-1000 0 1000
2.5e-07 0.015

ENSG00000287354
0.04
0.02
0
-1000 0 1000
2.6e-07 0.036

ENSG00000263427
0.04
0.02
0
-1000 0 1000
2.7e-07 0.041

PLPPR5-AS1
0.04
0.02
0
-1000 0 1000
2.6e-07 0.033

IGIP
0.04
0.02
0
-1000 0 1000
2.1e-07 0.025

CYP2J2
0.04
0.02
0
-1000 0 1000
2.2e-07 0.033

HCN1
0.04
0.02
0
-1000 0 1000
2.1e-07 0.079

ENSG00000286746
0.04
0.02
0
-1000 0 1000
6.1e-07 0.036

LINC00570
0.04
0.02
0
-1000 0 1000
5.7e-07 0.015

ENSG00000279806
0.04
0.02
0
-1000 0 1000
3.4e-07 0.017

ENSG00000283273
0.04
0.02
0
-1000 0 1000
2.8e-07 0.02

ENSG00000285128
0.04
0.02
0
-1000 0 1000
2.1e-07 0.071

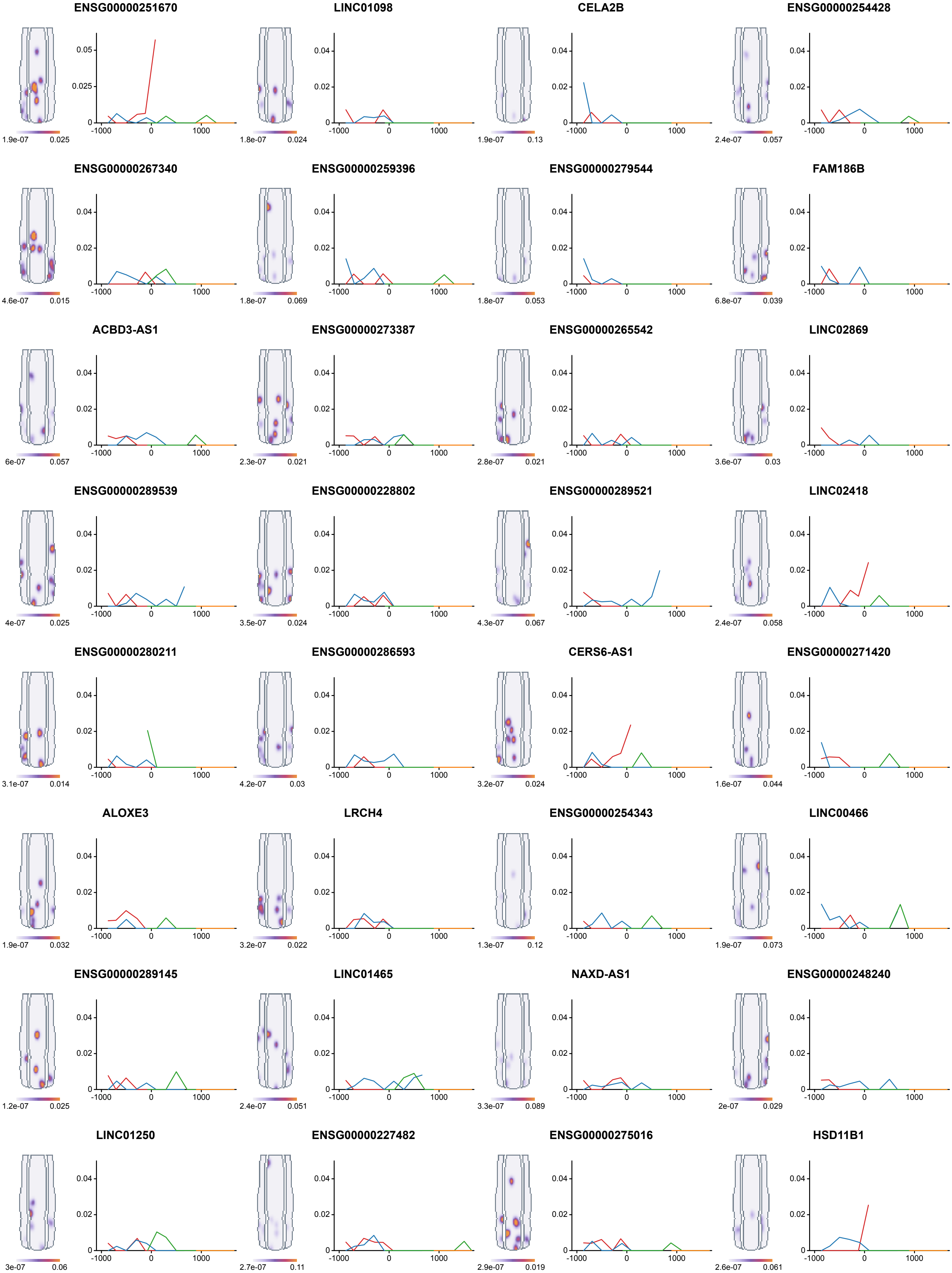

ENSG00000251670
0.05
0.025
0
-1000 0 1000
1.9e-07 0.025

LINC01098
0.04
0.02
0
-1000 0 1000
1.8e-07 0.024

CELA2B
0.04
0.02
0
-1000 0 1000
1.9e-07 0.13

ENSG00000254428
0.04
0.02
0
-1000 0 1000
2.4e-07 0.057

ENSG00000267340
0.04
0.02
0
-1000 0 1000
4.6e-07 0.015

ENSG00000259396
0.04
0.02
0
-1000 0 1000
1.8e-07 0.069

ENSG00000279544
0.04
0.02
0
-1000 0 1000
1.8e-07 0.053

FAM186B
0.04
0.02
0
-1000 0 1000
6.8e-07 0.039

ACBD3-AS1
0.04
0.02
0
-1000 0 1000
6e-07 0.057

ENSG00000273387
0.04
0.02
0
-1000 0 1000
2.3e-07 0.021

ENSG00000265542
0.04
0.02
0
-1000 0 1000
2.8e-07 0.021

LINC02869
0.04
0.02
0
-1000 0 1000
3.6e-07 0.03

ENSG00000289539
0.04
0.02
0
-1000 0 1000
4e-07 0.025

ENSG00000228802
0.04
0.02
0
-1000 0 1000
3.5e-07 0.024

ENSG00000289521
0.04
0.02
0
-1000 0 1000
4.3e-07 0.067

LINC02418
0.04
0.02
0
-1000 0 1000
2.4e-07 0.058

ENSG00000280211
0.04
0.02
0
-1000 0 1000
3.1e-07 0.014

ENSG00000286593
0.04
0.02
0
-1000 0 1000
4.2e-07 0.03

CERS6-AS1
0.04
0.02
0
-1000 0 1000
3.2e-07 0.024

ENSG00000271420
0.04
0.02
0
-1000 0 1000
1.6e-07 0.044

ALOXE3
0.04
0.02
0
-1000 0 1000
1.9e-07 0.032

LRCH4
0.04
0.02
0
-1000 0 1000
3.2e-07 0.022

ENSG00000254343
0.04
0.02
0
-1000 0 1000
1.3e-07 0.12

LINC00466
0.04
0.02
0
-1000 0 1000
1.9e-07 0.073

ENSG00000289145
0.04
0.02
0
-1000 0 1000
1.2e-07 0.025

LINC01465
0.04
0.02
0
-1000 0 1000
2.4e-07 0.051

NAXD-AS1
0.04
0.02
0
-1000 0 1000
3.3e-07 0.089

ENSG00000248240
0.04
0.02
0
-1000 0 1000
2e-07 0.029

LINC01250
0.04
0.02
0
-1000 0 1000
3e-07 0.06

ENSG00000227482
0.04
0.02
0
-1000 0 1000
2.7e-07 0.11

ENSG00000275016
0.04
0.02
0
-1000 0 1000
2.9e-07 0.019

HSD11B1
0.04
0.02
0
-1000 0 1000
2.6e-07 0.061

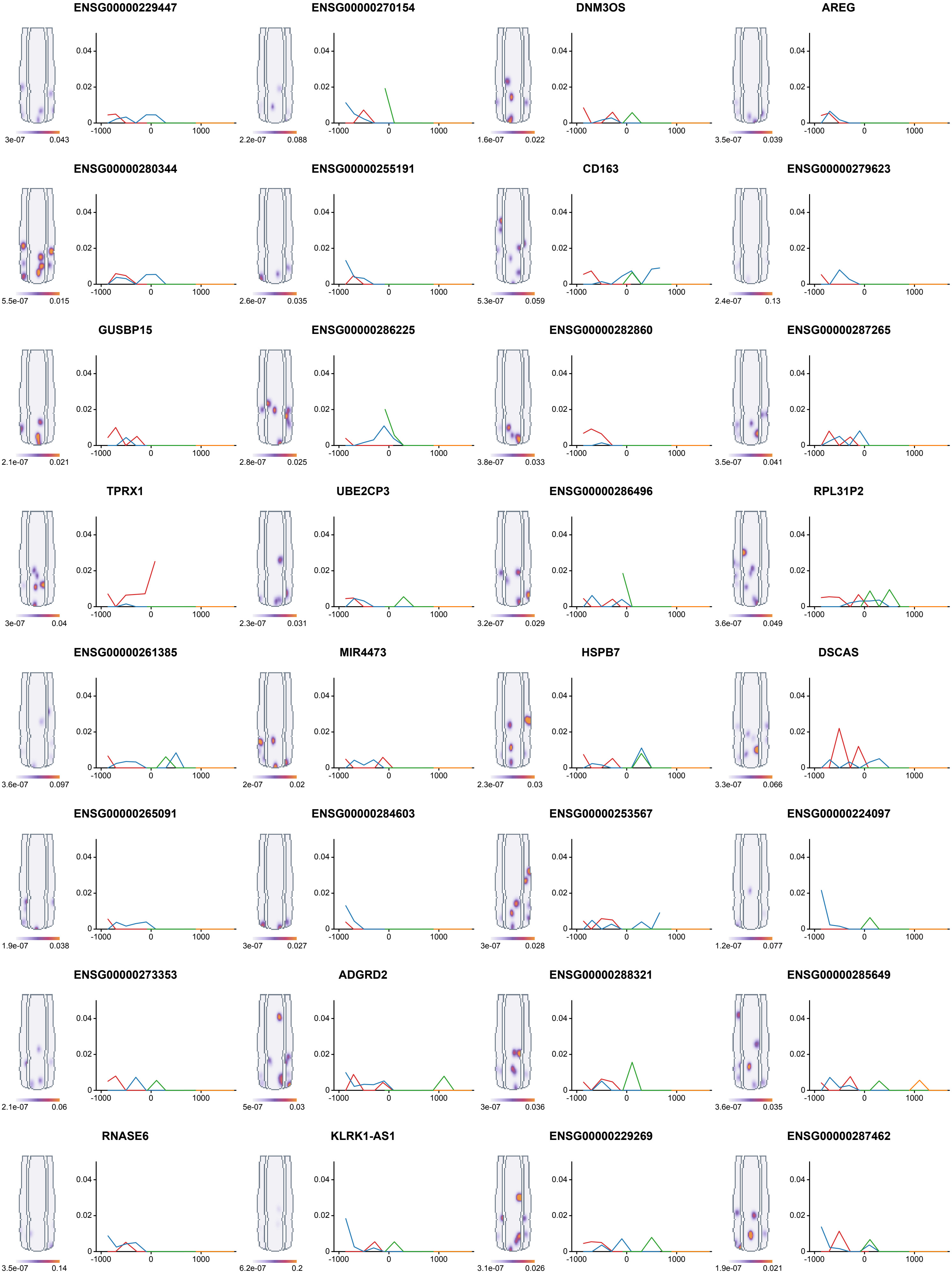

ENSG00000229447
0.04
0.02
0
-1000 0 1000
3e-07 0.043
ENSG00000270154
0.04
0.02
0
-1000 0 1000
2.2e-07 0.088
DNM3OS
0.04
0.02
0
-1000 0 1000
1.6e-07 0.022
AREG
0.04
0.02
0
-1000 0 1000
3.5e-07 0.039
ENSG00000280344
0.04
0.02
0
-1000 0 1000
5.5e-07 0.015
ENSG00000255191
0.04
0.02
0
-1000 0 1000
2.6e-07 0.035
CD163
0.04
0.02
0
-1000 0 1000
5.3e-07 0.059
ENSG00000279623
0.04
0.02
0
-1000 0 1000
2.4e-07 0.13
GUSBP15
0.04
0.02
0
-1000 0 1000
2.1e-07 0.021
ENSG00000286225
0.04
0.02
0
-1000 0 1000
2.8e-07 0.025
ENSG00000282860
0.04
0.02
0
-1000 0 1000
3.8e-07 0.033
ENSG00000287265
0.04
0.02
0
-1000 0 1000
3.5e-07 0.041
TPRX1
0.04
0.02
0
-1000 0 1000
3e-07 0.04
UBE2CP3
0.04
0.02
0
-1000 0 1000
2.3e-07 0.031
ENSG00000286496
0.04
0.02
0
-1000 0 1000
3.2e-07 0.029
RPL31P2
0.04
0.02
0
-1000 0 1000
3.6e-07 0.049
ENSG00000261385
0.04
0.02
0
-1000 0 1000
3.6e-07 0.097
MIR4473
0.04
0.02
0
-1000 0 1000
2e-07 0.02
HSPB7
0.04
0.02
0
-1000 0 1000
2.3e-07 0.03
DSCAS
0.04
0.02
0
-1000 0 1000
3.3e-07 0.066
ENSG00000265091
0.04
0.02
0
-1000 0 1000
1.9e-07 0.038
ENSG00000284603
0.04
0.02
0
-1000 0 1000
3e-07 0.027
ENSG00000253567
0.04
0.02
0
-1000 0 1000
3e-07 0.028
ENSG00000224097
0.04
0.02
0
-1000 0 1000
1.2e-07 0.077
ENSG00000273353
0.04
0.02
0
-1000 0 1000
2.1e-07 0.06
ADGRD2
0.04
0.02
0
-1000 0 1000
5e-07 0.03
ENSG00000288321
0.04
0.02
0
-1000 0 1000
3e-07 0.036
ENSG00000285649
0.04
0.02
0
-1000 0 1000
3.6e-07 0.035
RNASE6
0.04
0.02
0
-1000 0 1000
3.5e-07 0.14
KLRK1-AS1
0.04
0.02
0
-1000 0 1000
6.2e-07 0.2
ENSG00000229269
0.04
0.02
0
-1000 0 1000
3.1e-07 0.026
ENSG00000287462
0.04
0.02
0
-1000 0 1000
1.9e-07 0.021

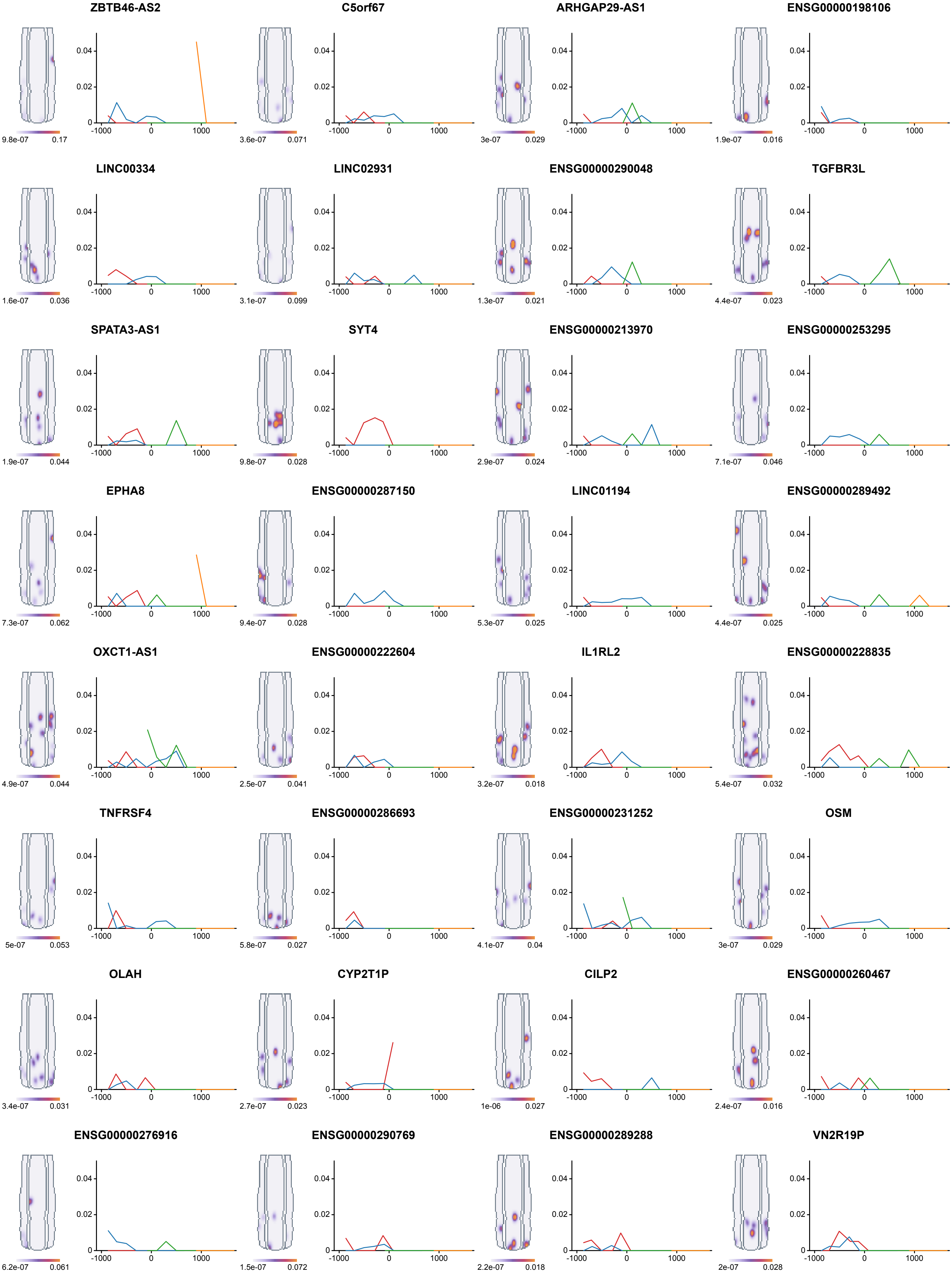

ZBTB46-AS2
9.8e-07 0.17
0.04
0.02
0
-1000 0 1000
C5orf67
3.6e-07 0.071
0.04
0.02
0
-1000 0 1000
ARHGAP29-AS1
3e-07 0.029
0.04
0.02
0
-1000 0 1000
ENSG00000198106
1.9e-07 0.016
0.04
0.02
0
-1000 0 1000
LINC00334
1.6e-07 0.036
0.04
0.02
0
-1000 0 1000
LINC02931
3.1e-07 0.099
0.04
0.02
0
-1000 0 1000
ENSG00000290048
1.3e-07 0.021
0.04
0.02
0
-1000 0 1000
TGFBR3L
4.4e-07 0.023
0.04
0.02
0
-1000 0 1000
SPATA3-AS1
1.9e-07 0.044
0.04
0.02
0
-1000 0 1000
SYT4
9.8e-07 0.028
0.04
0.02
0
-1000 0 1000
ENSG00000213970
2.9e-07 0.024
0.04
0.02
0
-1000 0 1000
ENSG00000253295
7.1e-07 0.046
0.04
0.02
0
-1000 0 1000
EPHA8
7.3e-07 0.062
0.04
0.02
0
-1000 0 1000
ENSG00000287150
9.4e-07 0.028
0.04
0.02
0
-1000 0 1000
LINC01194
5.3e-07 0.025
0.04
0.02
0
-1000 0 1000
ENSG00000289492
4.4e-07 0.025
0.04
0.02
0
-1000 0 1000
OXCT1-AS1
4.9e-07 0.044
0.04
0.02
0
-1000 0 1000
ENSG00000222604
2.5e-07 0.041
0.04
0.02
0
-1000 0 1000
IL1RL2
3.2e-07 0.018
0.04
0.02
0
-1000 0 1000
ENSG00000228835
5.4e-07 0.032
0.04
0.02
0
-1000 0 1000
TNFRSF4
5e-07 0.053
0.04
0.02
0
-1000 0 1000
ENSG00000286693
5.8e-07 0.027
0.04
0.02
0
-1000 0 1000
ENSG00000231252
4.1e-07 0.04
0.04
0.02
0
-1000 0 1000
OSM
3e-07 0.029
0.04
0.02
0
-1000 0 1000
OLAH
3.4e-07 0.031
0.04
0.02
0
-1000 0 1000
CYP2T1P
2.7e-07 0.023
0.04
0.02
0
-1000 0 1000
CILP2
1e-06 0.027
0.04
0.02
0
-1000 0 1000
ENSG00000260467
2.4e-07 0.016
0.04
0.02
0
-1000 0 1000
ENSG00000276916
6.2e-07 0.061
0.04
0.02
0
-1000 0 1000
ENSG00000290769
1.5e-07 0.072
0.04
0.02
0
-1000 0 1000
ENSG00000289288
2.2e-07 0.018
0.04
0.02
0
-1000 0 1000
VN2R19P
2e-07 0.028
0.04
0.02
0
-1000 0 1000

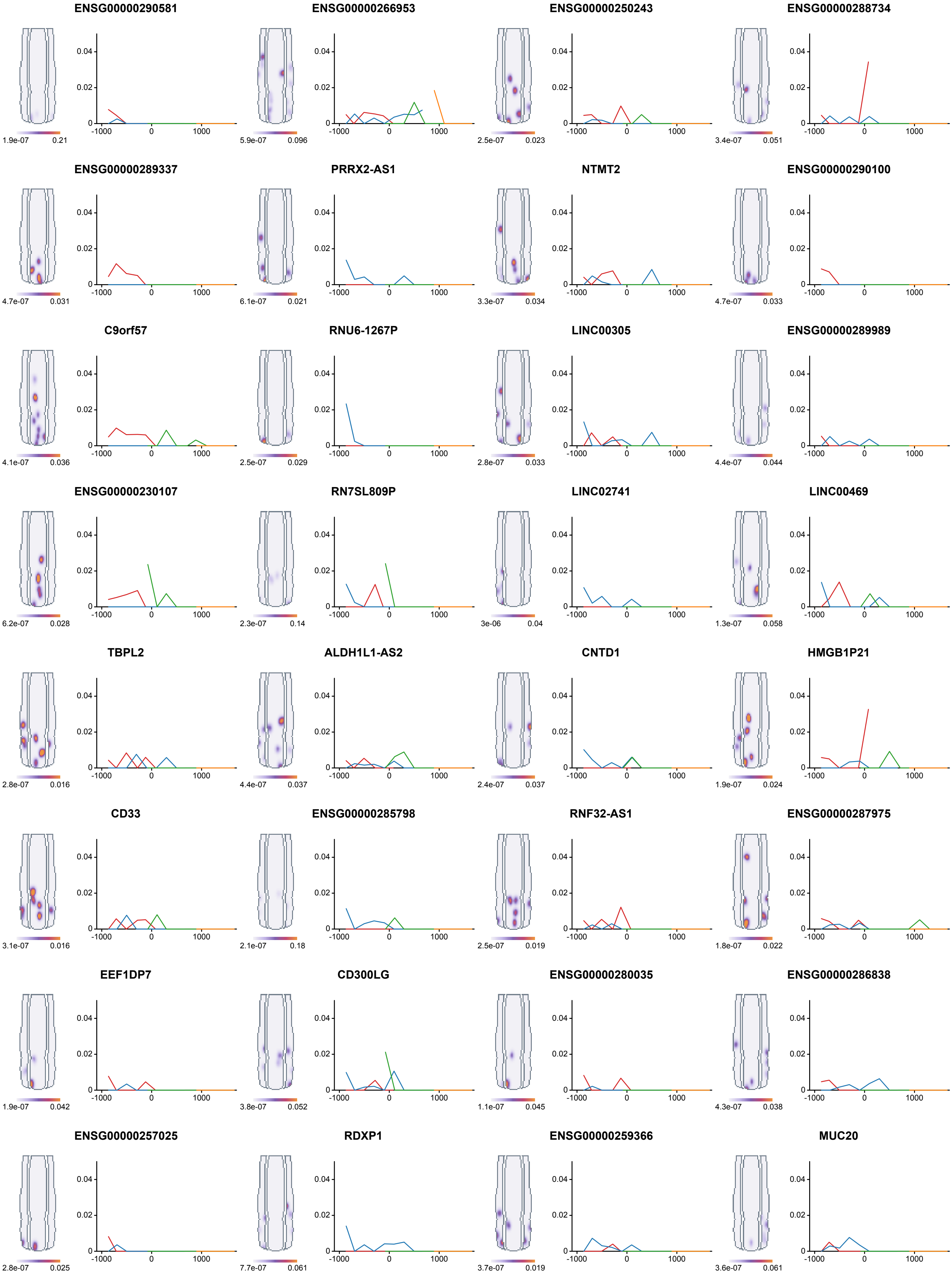

ENSG00000290581
0.04
0.02
0
-1000 0 1000
1.9e-07 0.21

ENSG00000266953
0.04
0.02
0
-1000 0 1000
5.9e-07 0.096

ENSG00000250243
0.04
0.02
0
-1000 0 1000
2.5e-07 0.023

ENSG00000288734
0.04
0.02
0
-1000 0 1000
3.4e-07 0.051

ENSG00000289337
0.04
0.02
0
-1000 0 1000
4.7e-07 0.031

PRRX2-AS1
0.04
0.02
0
-1000 0 1000
6.1e-07 0.021

NTMT2
0.04
0.02
0
-1000 0 1000
3.3e-07 0.034

ENSG00000290100
0.04
0.02
0
-1000 0 1000
4.7e-07 0.033

C9orf57
0.04
0.02
0
-1000 0 1000
4.1e-07 0.036

RNU6-1267P
0.04
0.02
0
-1000 0 1000
2.5e-07 0.029

LINC00305
0.04
0.02
0
-1000 0 1000
2.8e-07 0.033

ENSG00000289989
0.04
0.02
0
-1000 0 1000
4.4e-07 0.044

ENSG00000230107
0.04
0.02
0
-1000 0 1000
6.2e-07 0.028

RN7SL809P
0.04
0.02
0
-1000 0 1000
2.3e-07 0.14

LINC02741
0.04
0.02
0
-1000 0 1000
3e-06 0.04

LINC00469
0.04
0.02
0
-1000 0 1000
1.3e-07 0.058

TBPL2
0.04
0.02
0
-1000 0 1000
2.8e-07 0.016

ALDH1L1-AS2
0.04
0.02
0
-1000 0 1000
4.4e-07 0.037

CNTD1
0.04
0.02
0
-1000 0 1000
2.4e-07 0.037

HMGB1P21
0.04
0.02
0
-1000 0 1000
1.9e-07 0.024

CD33
0.04
0.02
0
-1000 0 1000
3.1e-07 0.016

ENSG00000285798
0.04
0.02
0
-1000 0 1000
2.1e-07 0.18

RNF32-AS1
0.04
0.02
0
-1000 0 1000
2.5e-07 0.019

ENSG00000287975
0.04
0.02
0
-1000 0 1000
1.8e-07 0.022

EEF1DP7
0.04
0.02
0
-1000 0 1000
1.9e-07 0.042

CD300LG
0.04
0.02
0
-1000 0 1000
3.8e-07 0.052

ENSG00000280035
0.04
0.02
0
-1000 0 1000
1.1e-07 0.045

ENSG00000286838
0.04
0.02
0
-1000 0 1000
4.3e-07 0.038

ENSG00000257025
0.04
0.02
0
-1000 0 1000
2.8e-07 0.025

RDXP1
0.04
0.02
0
-1000 0 1000
7.7e-07 0.061

ENSG00000259366
0.04
0.02
0
-1000 0 1000
3.7e-07 0.019

MUC20
0.04
0.02
0
-1000 0 1000
3.6e-07 0.061

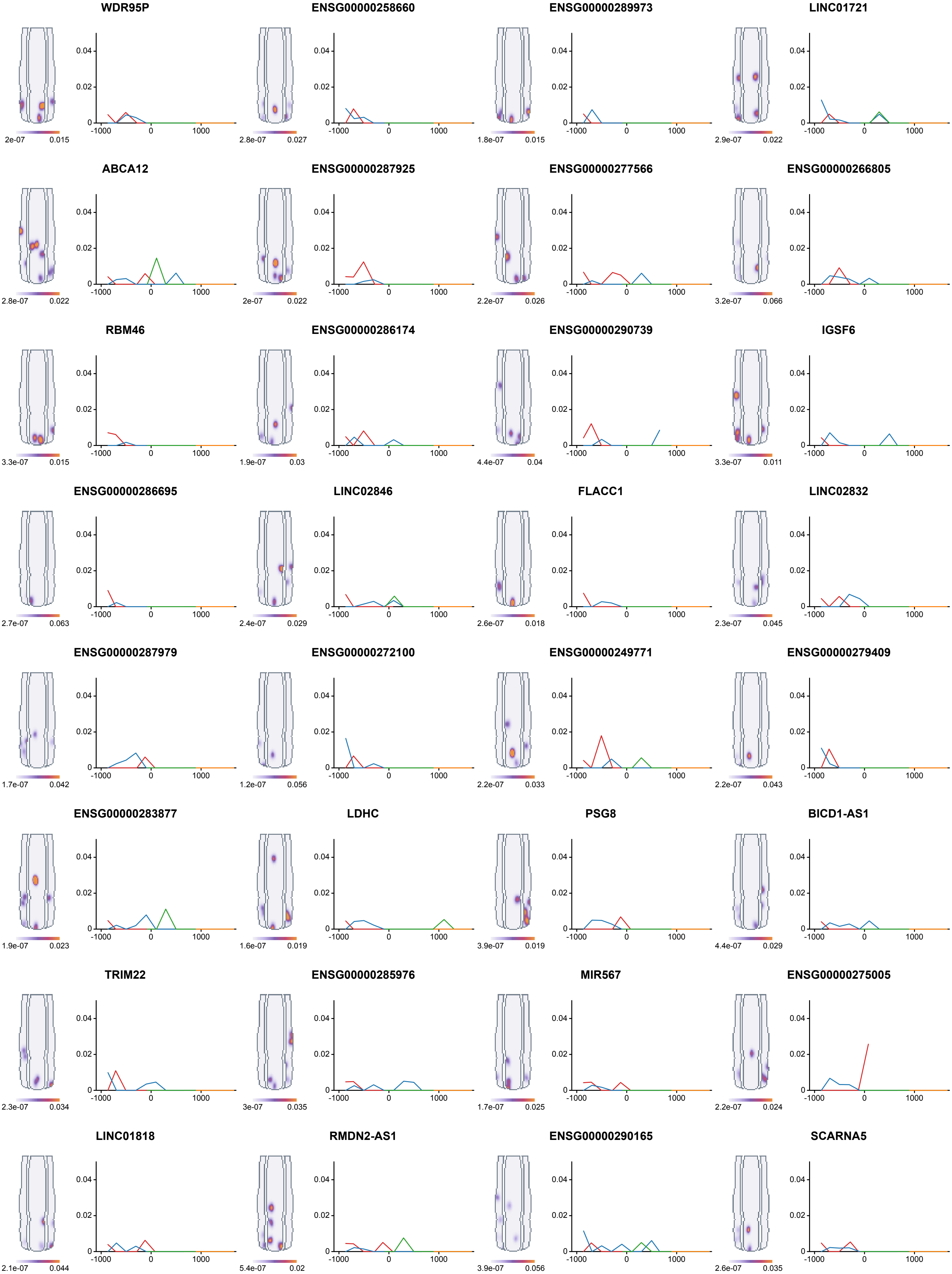

WDR95P
0.04
0.02
0
-1000 0 1000
2e-07 0.015
ENSG00000258660
0.04
0.02
0
-1000 0 1000
2.8e-07 0.027
ENSG00000289973
0.04
0.02
0
-1000 0 1000
1.8e-07 0.015
LINC01721
0.04
0.02
0
-1000 0 1000
2.9e-07 0.022
ABCA12
0.04
0.02
0
-1000 0 1000
2.8e-07 0.022
ENSG00000287925
0.04
0.02
0
-1000 0 1000
2e-07 0.022
ENSG00000277566
0.04
0.02
0
-1000 0 1000
2.2e-07 0.026
ENSG00000266805
0.04
0.02
0
-1000 0 1000
3.2e-07 0.066
RBM46
0.04
0.02
0
-1000 0 1000
3.3e-07 0.015
ENSG00000286174
0.04
0.02
0
-1000 0 1000
1.9e-07 0.03
ENSG00000290739
0.04
0.02
0
-1000 0 1000
4.4e-07 0.04
IGSF6
0.04
0.02
0
-1000 0 1000
3.3e-07 0.011
ENSG00000286695
0.04
0.02
0
-1000 0 1000
2.7e-07 0.063
LINC02846
0.04
0.02
0
-1000 0 1000
2.4e-07 0.029
FLACC1
0.04
0.02
0
-1000 0 1000
2.6e-07 0.018
LINC02832
0.04
0.02
0
-1000 0 1000
2.3e-07 0.045
ENSG00000287979
0.04
0.02
0
-1000 0 1000
1.7e-07 0.042
ENSG00000272100
0.04
0.02
0
-1000 0 1000
1.2e-07 0.056
ENSG00000249771
0.04
0.02
0
-1000 0 1000
2.2e-07 0.033
ENSG00000279409
0.04
0.02
0
-1000 0 1000
2.2e-07 0.043
ENSG00000283877
0.04
0.02
0
-1000 0 1000
1.9e-07 0.023
LDHC
0.04
0.02
0
-1000 0 1000
1.6e-07 0.019
PSG8
0.04
0.02
0
-1000 0 1000
3.9e-07 0.019
BICD1-AS1
0.04
0.02
0
-1000 0 1000
4.4e-07 0.029
TRIM22
0.04
0.02
0
-1000 0 1000
2.3e-07 0.034
ENSG00000285976
0.04
0.02
0
-1000 0 1000
3e-07 0.035
MIR567
0.04
0.02
0
-1000 0 1000
1.7e-07 0.025
ENSG00000275005
0.04
0.02
0
-1000 0 1000
2.2e-07 0.024
LINC01818
0.04
0.02
0
-1000 0 1000
2.1e-07 0.044
RMDN2-AS1
0.04
0.02
0
-1000 0 1000
5.4e-07 0.02
ENSG00000290165
0.04
0.02
0
-1000 0 1000
3.9e-07 0.056
SCARNA5
0.04
0.02
0
-1000 0 1000
2.6e-07 0.035

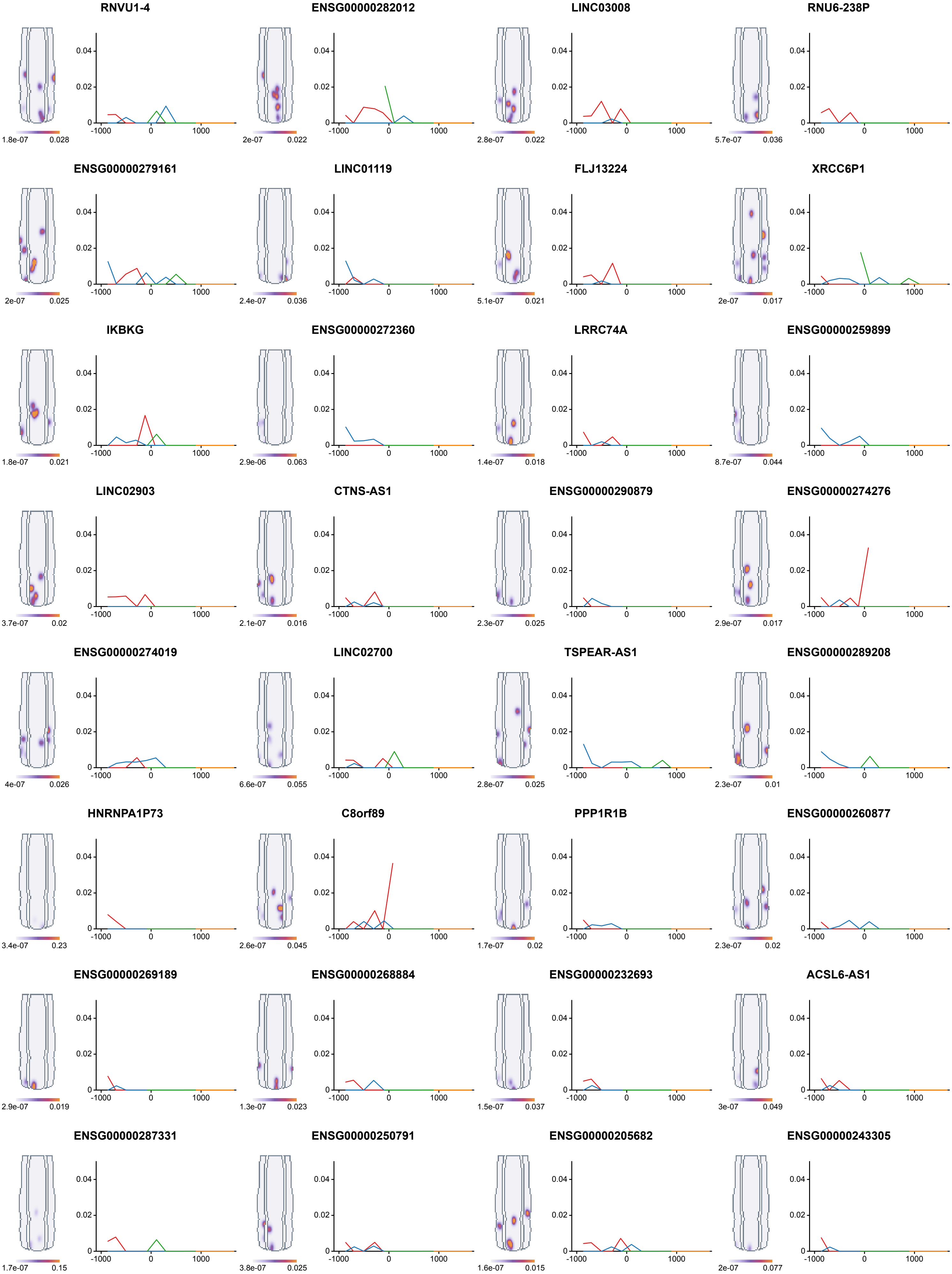

RNVU1-4
0.04
0.02
0
-1000 0 1000
1.8e-07 0.028

ENSG00000282012
0.04
0.02
0
-1000 0 1000
2e-07 0.022

LINC03008
0.04
0.02
0
-1000 0 1000
2.8e-07 0.022

RNU6-238P
0.04
0.02
0
-1000 0 1000
5.7e-07 0.036

ENSG00000279161
0.04
0.02
0
-1000 0 1000
2e-07 0.025

LINC01119
0.04
0.02
0
-1000 0 1000
2.4e-07 0.036

FLJ13224
0.04
0.02
0
-1000 0 1000
5.1e-07 0.021

XRCC6P1
0.04
0.02
0
-1000 0 1000
2e-07 0.017

IKBKG
0.04
0.02
0
-1000 0 1000
1.8e-07 0.021

ENSG00000272360
0.04
0.02
0
-1000 0 1000
2.9e-06 0.063

LRRC74A
0.04
0.02
0
-1000 0 1000
1.4e-07 0.018

ENSG00000259899
0.04
0.02
0
-1000 0 1000
8.7e-07 0.044

LINC02903
0.04
0.02
0
-1000 0 1000
3.7e-07 0.02

CTNS-AS1
0.04
0.02
0
-1000 0 1000
2.1e-07 0.016

ENSG00000290879
0.04
0.02
0
-1000 0 1000
2.3e-07 0.025

ENSG00000274276
0.04
0.02
0
-1000 0 1000
2.9e-07 0.017

ENSG00000274019
0.04
0.02
0
-1000 0 1000
4e-07 0.026

LINC02700
0.04
0.02
0
-1000 0 1000
6.6e-07 0.055

TSPEAR-AS1
0.04
0.02
0
-1000 0 1000
2.8e-07 0.025

ENSG00000289208
0.04
0.02
0
-1000 0 1000
2.3e-07 0.01

HNRNPA1P73
0.04
0.02
0
-1000 0 1000
3.4e-07 0.23

C8orf89
0.04
0.02
0
-1000 0 1000
2.6e-07 0.045

PPP1R1B
0.04
0.02
0
-1000 0 1000
1.7e-07 0.02

ENSG00000260877
0.04
0.02
0
-1000 0 1000
2.3e-07 0.02

ENSG00000269189
0.04
0.02
0
-1000 0 1000
2.9e-07 0.019

ENSG00000268884
0.04
0.02
0
-1000 0 1000
1.3e-07 0.023

ENSG00000232693
0.04
0.02
0
-1000 0 1000
1.5e-07 0.037

ACSL6-AS1
0.04
0.02
0
-1000 0 1000
3e-07 0.049

ENSG00000287331
0.04
0.02
0
-1000 0 1000
1.7e-07 0.15

ENSG00000250791
0.04
0.02
0
-1000 0 1000
3.8e-07 0.025

ENSG00000205682
0.04
0.02
0
-1000 0 1000
1.6e-07 0.015

ENSG00000243305
0.04
0.02
0
-1000 0 1000
2e-07 0.077

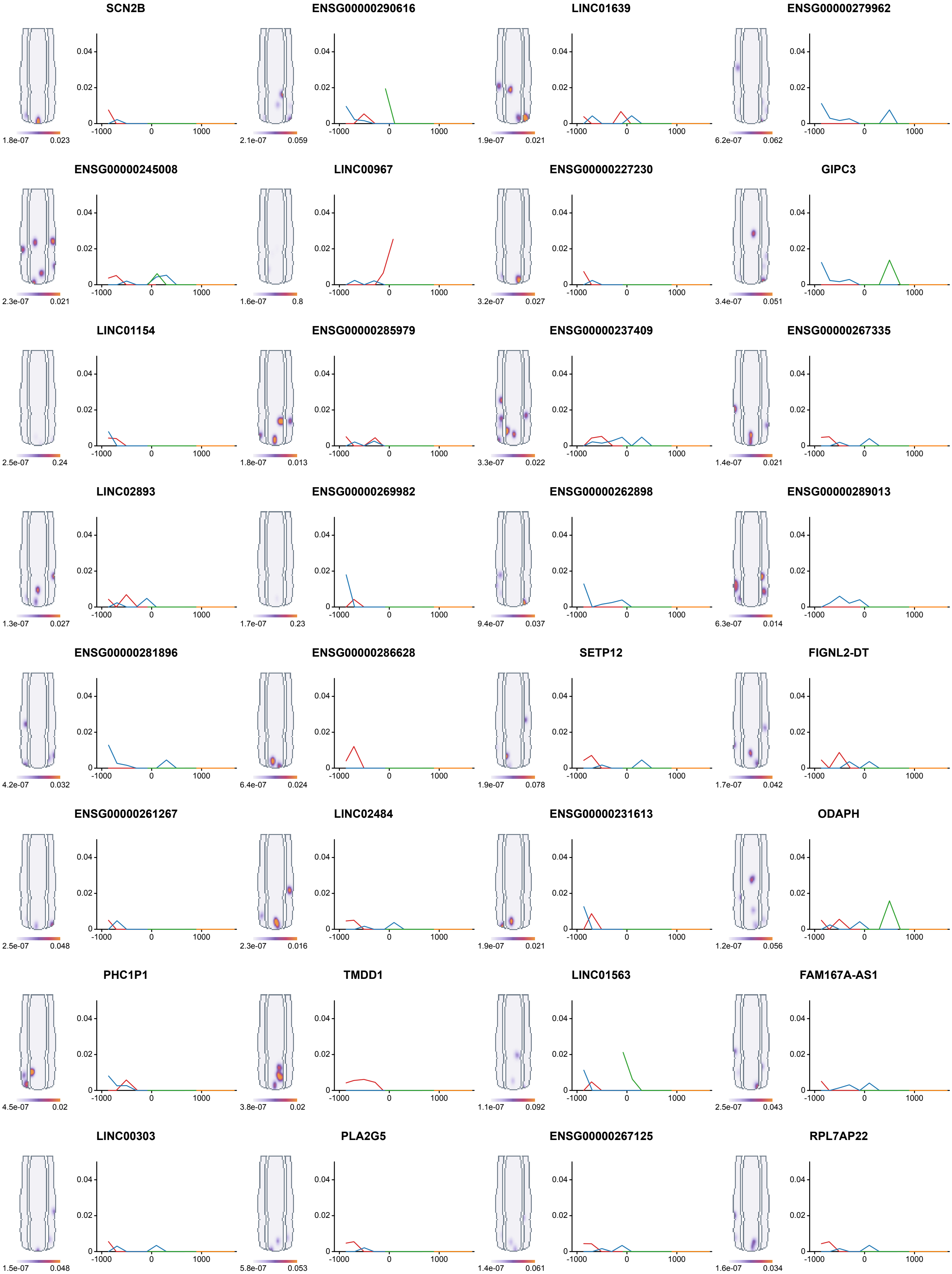

SCN2B
0.04
0.02
0
-1000 0 1000
1.8e-07 0.023
ENSG00000290616
0.04
0.02
0
-1000 0 1000
2.1e-07 0.059
LINC01639
0.04
0.02
0
-1000 0 1000
1.9e-07 0.021
ENSG00000279962
0.04
0.02
0
-1000 0 1000
6.2e-07 0.062
ENSG00000245008
0.04
0.02
0
-1000 0 1000
2.3e-07 0.021
LINC00967
0.04
0.02
0
-1000 0 1000
1.6e-07 0.8
ENSG00000227230
0.04
0.02
0
-1000 0 1000
3.2e-07 0.027
GIPC3
0.04
0.02
0
-1000 0 1000
3.4e-07 0.051
LINC01154
0.04
0.02
0
-1000 0 1000
2.5e-07 0.24
ENSG00000285979
0.04
0.02
0
-1000 0 1000
1.8e-07 0.013
ENSG00000237409
0.04
0.02
0
-1000 0 1000
3.3e-07 0.022
ENSG00000267335
0.04
0.02
0
-1000 0 1000
1.4e-07 0.021
LINC02893
0.04
0.02
0
-1000 0 1000
1.3e-07 0.027
ENSG00000269982
0.04
0.02
0
-1000 0 1000
1.7e-07 0.23
ENSG00000262898
0.04
0.02
0
-1000 0 1000
9.4e-07 0.037
ENSG00000289013
0.04
0.02
0
-1000 0 1000
6.3e-07 0.014
ENSG00000281896
0.04
0.02
0
-1000 0 1000
4.2e-07 0.032
ENSG00000286628
0.04
0.02
0
-1000 0 1000
6.4e-07 0.024
SETP12
0.04
0.02
0
-1000 0 1000
1.9e-07 0.078
FIGNL2-DT
0.04
0.02
0
-1000 0 1000
1.7e-07 0.042
ENSG00000261267
0.04
0.02
0
-1000 0 1000
2.5e-07 0.048
LINC02484
0.04
0.02
0
-1000 0 1000
2.3e-07 0.016
ENSG00000231613
0.04
0.02
0
-1000 0 1000
1.9e-07 0.021
ODAPH
0.04
0.02
0
-1000 0 1000
1.2e-07 0.056
PHC1P1
0.04
0.02
0
-1000 0 1000
4.5e-07 0.02
TMDD1
0.04
0.02
0
-1000 0 1000
3.8e-07 0.02
LINC01563
0.04
0.02
0
-1000 0 1000
1.1e-07 0.092
FAM167A-AS1
0.04
0.02
0
-1000 0 1000
2.5e-07 0.043
LINC00303
0.04
0.02
0
-1000 0 1000
1.5e-07 0.048
PLA2G5
0.04
0.02
0
-1000 0 1000
5.8e-07 0.053
ENSG00000267125
0.04
0.02
0
-1000 0 1000
1.4e-07 0.061
RPL7AP22
0.04
0.02
0
-1000 0 1000
1.6e-07 0.034

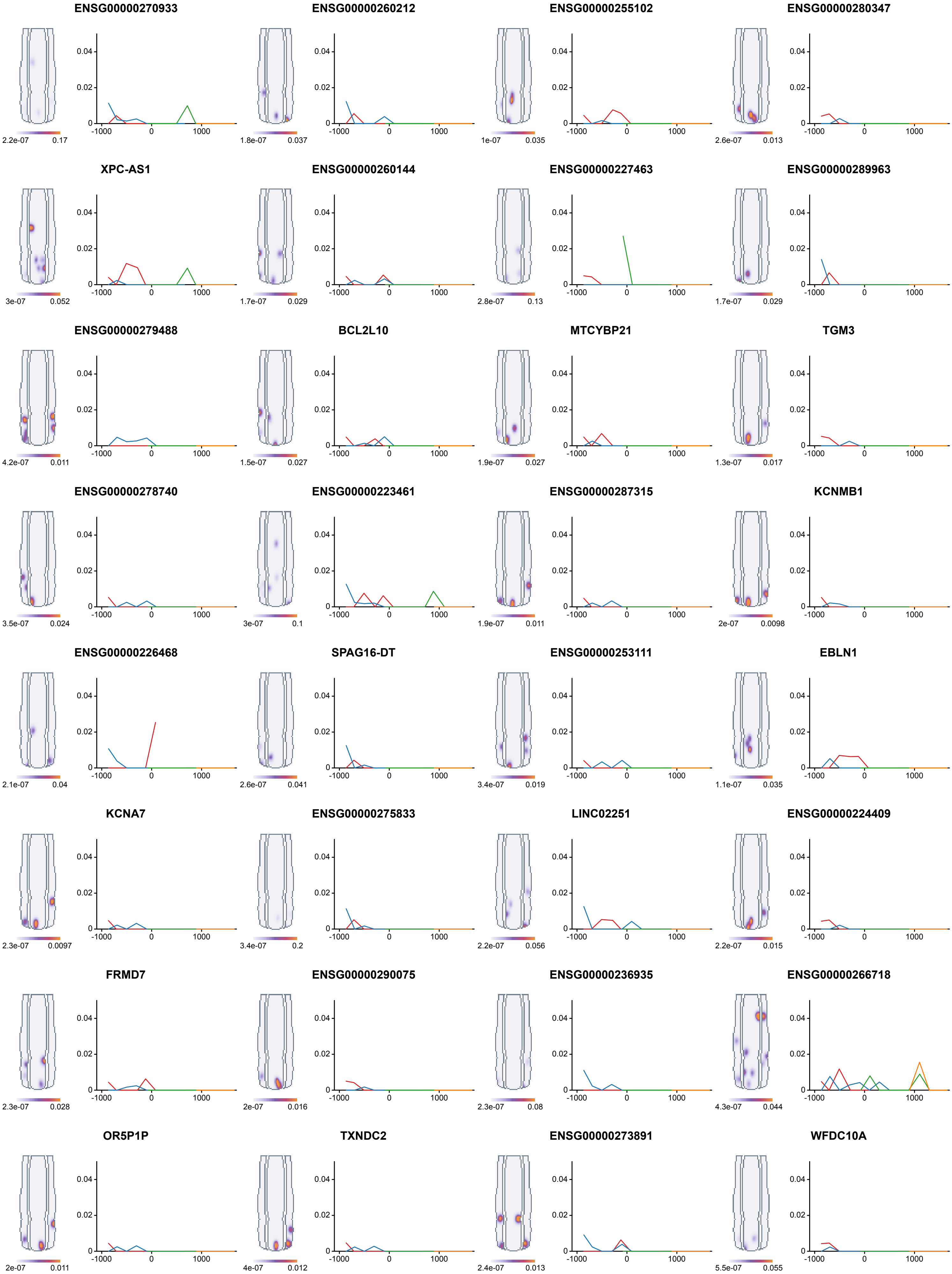

ENSG00000270933
0.04
0.02
0
-1000 0 1000
2.2e-07 0.17
ENSG00000260212
0.04
0.02
0
-1000 0 1000
1.8e-07 0.037
ENSG00000255102
0.04
0.02
0
-1000 0 1000
1e-07 0.035
ENSG00000280347
0.04
0.02
0
-1000 0 1000
2.6e-07 0.013
XPC-AS1
0.04
0.02
0
-1000 0 1000
3e-07 0.052
ENSG00000260144
0.04
0.02
0
-1000 0 1000
1.7e-07 0.029
ENSG00000227463
0.04
0.02
0
-1000 0 1000
2.8e-07 0.13
ENSG00000289963
0.04
0.02
0
-1000 0 1000
1.7e-07 0.029
ENSG00000279488
0.04
0.02
0
-1000 0 1000
4.2e-07 0.011
BCL2L10
0.04
0.02
0
-1000 0 1000
1.5e-07 0.027
MTCYBP21
0.04
0.02
0
-1000 0 1000
1.9e-07 0.027
TGM3
0.04
0.02
0
-1000 0 1000
1.3e-07 0.017
ENSG00000278740
0.04
0.02
0
-1000 0 1000
3.5e-07 0.024
ENSG00000223461
0.04
0.02
0
-1000 0 1000
3e-07 0.1
ENSG00000287315
0.04
0.02
0
-1000 0 1000
1.9e-07 0.011
KCNMB1
0.04
0.02
0
-1000 0 1000
2e-07 0.0098
ENSG00000226468
0.04
0.02
0
-1000 0 1000
2.1e-07 0.04
SPAG16-DT
0.04
0.02
0
-1000 0 1000
2.6e-07 0.041
ENSG00000253111
0.04
0.02
0
-1000 0 1000
3.4e-07 0.019
EBLN1
0.04
0.02
0
-1000 0 1000
1.1e-07 0.035
KCNA7
0.04
0.02
0
-1000 0 1000
2.3e-07 0.0097
ENSG00000275833
0.04
0.02
0
-1000 0 1000
3.4e-07 0.2
LINC02251
0.04
0.02
0
-1000 0 1000
2.2e-07 0.056
ENSG00000224409
0.04
0.02
0
-1000 0 1000
2.2e-07 0.015
FRMD7
0.04
0.02
0
-1000 0 1000
2.3e-07 0.028
ENSG00000290075
0.04
0.02
0
-1000 0 1000
2e-07 0.016
ENSG00000236935
0.04
0.02
0
-1000 0 1000
2.3e-07 0.08
ENSG00000266718
0.04
0.02
0
-1000 0 1000
4.3e-07 0.044
OR5P1P
0.04
0.02
0
-1000 0 1000
2e-07 0.011
TXNDC2
0.04
0.02
0
-1000 0 1000
4e-07 0.012
ENSG00000273891
0.04
0.02
0
-1000 0 1000
2.4e-07 0.013
WFDC10A
0.04
0.02
0
-1000 0 1000
5.5e-07 0.055

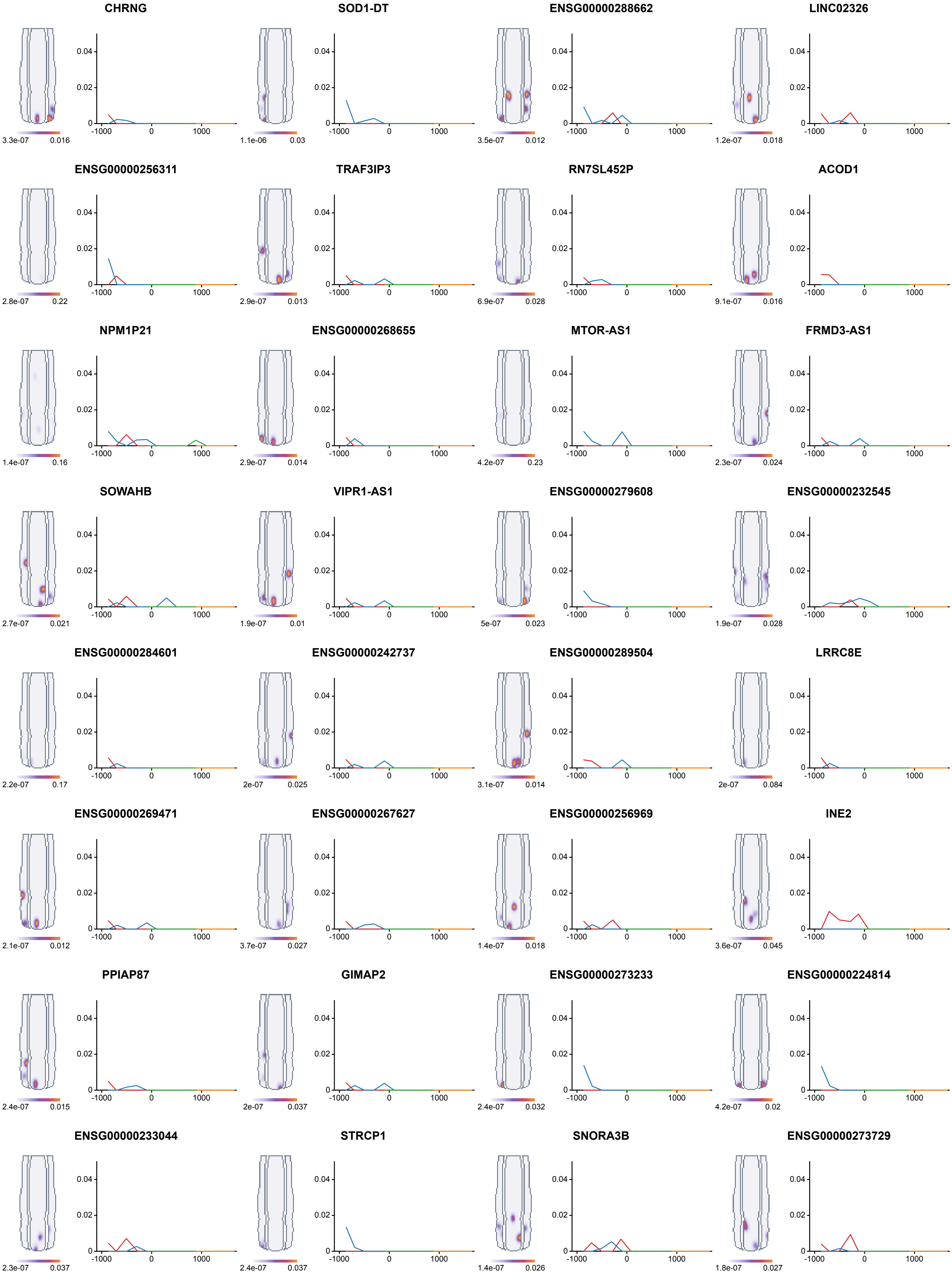

CHRNG
0.04
0.02
0
-1000 0 1000
3.3e-07 0.016
SOD1-DT
0.04
0.02
0
-1000 0 1000
1.1e-06 0.03
ENSG00000288662
0.04
0.02
0
-1000 0 1000
3.5e-07 0.012
LINC02326
0.04
0.02
0
-1000 0 1000
1.2e-07 0.018
ENSG00000256311
0.04
0.02
0
-1000 0 1000
2.8e-07 0.22
TRAF3IP3
0.04
0.02
0
-1000 0 1000
2.9e-07 0.013
RN7SL452P
0.04
0.02
0
-1000 0 1000
6.9e-07 0.028
ACOD1
0.04
0.02
0
-1000 0 1000
9.1e-07 0.016
NPM1P21
0.04
0.02
0
-1000 0 1000
1.4e-07 0.16
ENSG00000268655
0.04
0.02
0
-1000 0 1000
2.9e-07 0.014
MTOR-AS1
0.04
0.02
0
-1000 0 1000
4.2e-07 0.23
FRMD3-AS1
0.04
0.02
0
-1000 0 1000
2.3e-07 0.024
SOWAHB
0.04
0.02
0
-1000 0 1000
2.7e-07 0.021
VIPR1-AS1
0.04
0.02
0
-1000 0 1000
1.9e-07 0.01
ENSG00000279608
0.04
0.02
0
-1000 0 1000
5e-07 0.023
ENSG00000232545
0.04
0.02
0
-1000 0 1000
1.9e-07 0.028
ENSG00000284601
0.04
0.02
0
-1000 0 1000
2.2e-07 0.17
ENSG00000242737
0.04
0.02
0
-1000 0 1000
2e-07 0.025
ENSG00000289504
0.04
0.02
0
-1000 0 1000
3.1e-07 0.014
LRRC8E
0.04
0.02
0
-1000 0 1000
2e-07 0.084
ENSG00000269471
0.04
0.02
0
-1000 0 1000
2.1e-07 0.012
ENSG00000267627
0.04
0.02
0
-1000 0 1000
3.7e-07 0.027
ENSG00000256969
0.04
0.02
0
-1000 0 1000
1.4e-07 0.018
INE2
0.04
0.02
0
-1000 0 1000
3.6e-07 0.045
PPIAP87
0.04
0.02
0
-1000 0 1000
2.4e-07 0.015
GIMAP2
0.04
0.02
0
-1000 0 1000
2e-07 0.037
ENSG00000273233
0.04
0.02
0
-1000 0 1000
2.4e-07 0.032
ENSG00000224814
0.04
0.02
0
-1000 0 1000
4.2e-07 0.02
ENSG00000233044
0.04
0.02
0
-1000 0 1000
2.3e-07 0.037
STRCP1
0.04
0.02
0
-1000 0 1000
2.4e-07 0.037
SNORA3B
0.04
0.02
0
-1000 0 1000
1.4e-07 0.026
ENSG00000273729
0.04
0.02
0
-1000 0 1000
1.8e-07 0.027

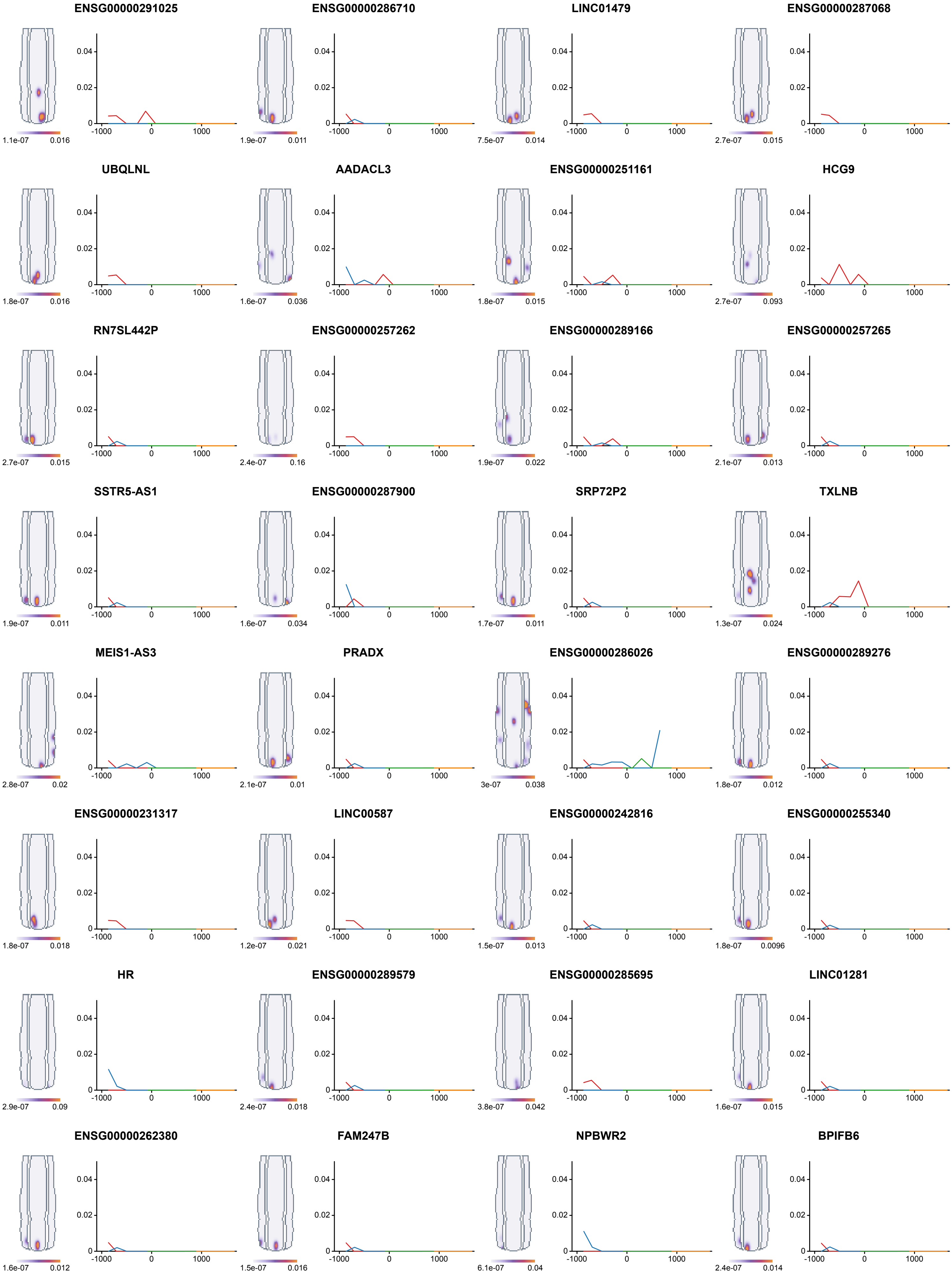

ENSG00000291025
0.04 0.02 0
-1000 0 1000
1.1e-07 0.016

ENSG00000286710
0.04 0.02 0
-1000 0 1000
1.9e-07 0.011

LINC01479
0.04 0.02 0
-1000 0 1000
7.5e-07 0.014

ENSG00000287068
0.04 0.02 0
-1000 0 1000
2.7e-07 0.015

UBQLNL
0.04 0.02 0
-1000 0 1000
1.8e-07 0.016

AADACL3
0.04 0.02 0
-1000 0 1000
1.6e-07 0.036

ENSG00000251161
0.04 0.02 0
-1000 0 1000
1.8e-07 0.015

HCG9
0.04 0.02 0
-1000 0 1000
2.7e-07 0.093

RN7SL442P
0.04 0.02 0
-1000 0 1000
2.7e-07 0.015

ENSG00000257262
0.04 0.02 0
-1000 0 1000
2.4e-07 0.16

ENSG00000289166
0.04 0.02 0
-1000 0 1000
1.9e-07 0.022

ENSG00000257265
0.04 0.02 0
-1000 0 1000
2.1e-07 0.013

SSTR5-AS1
0.04 0.02 0
-1000 0 1000
1.9e-07 0.011

ENSG00000287900
0.04 0.02 0
-1000 0 1000
1.6e-07 0.034

SRP72P2
0.04 0.02 0
-1000 0 1000
1.7e-07 0.011

TXLNB
0.04 0.02 0
-1000 0 1000
1.3e-07 0.024

MEIS1-AS3
0.04 0.02 0
-1000 0 1000
2.8e-07 0.02

PRADX
0.04 0.02 0
-1000 0 1000
2.1e-07 0.01

ENSG00000286026
0.04 0.02 0
-1000 0 1000
3e-07 0.038

ENSG00000289276
0.04 0.02 0
-1000 0 1000
1.8e-07 0.012

ENSG00000231317
0.04 0.02 0
-1000 0 1000
1.8e-07 0.018

LINC00587
0.04 0.02 0
-1000 0 1000
1.2e-07 0.021

ENSG00000242816
0.04 0.02 0
-1000 0 1000
1.5e-07 0.013

ENSG00000255340
0.04 0.02 0
-1000 0 1000
1.8e-07 0.0096

HR
0.04 0.02 0
-1000 0 1000
2.9e-07 0.09

ENSG00000289579
0.04 0.02 0
-1000 0 1000
2.4e-07 0.018

ENSG00000285695
0.04 0.02 0
-1000 0 1000
3.8e-07 0.042

LINC01281
0.04 0.02 0
-1000 0 1000
1.6e-07 0.015

ENSG00000262380
0.04 0.02 0
-1000 0 1000
1.6e-07 0.012

FAM247B
0.04 0.02 0
-1000 0 1000
1.5e-07 0.016

NPBWR2
0.04 0.02 0
-1000 0 1000
6.1e-07 0.04

BPIFB6
0.04 0.02 0
-1000 0 1000
2.4e-07 0.014

**ENSG00000289239**

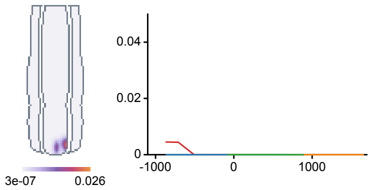


**SNORA28**

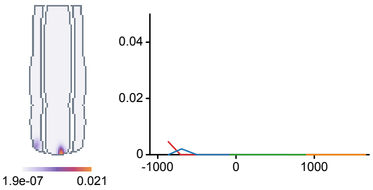


**ENSG00000286590**

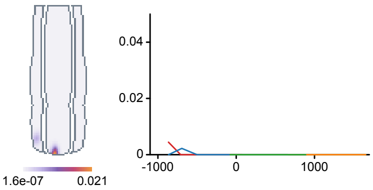


**ENSG00000248490**

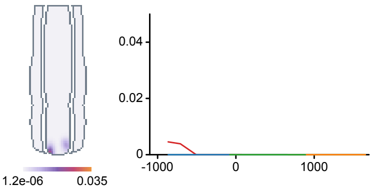


**ENSG00000251484**

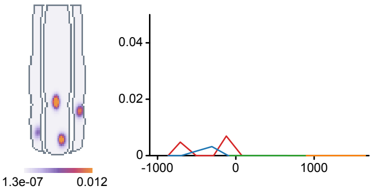


**DGKZP1**

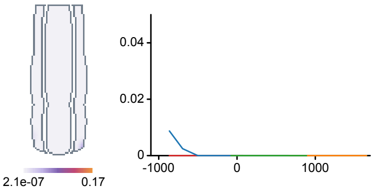


**LINC02926**

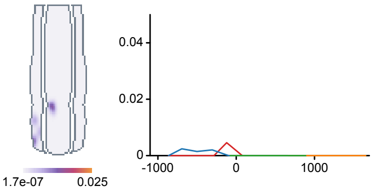
