## Supplemental Files 1-4 for "A tissue stiffness gradient patterns progenitor movements of the posterior body axis": Hernandez_et_al_Supplementary_File2.pdf

### Supplmentary file 2: Human CS9 embryo data, decreasing gradient.

*correspondence: fx220@cam.ac.uk


Here we present all identified genes with a decreasing gradient of expression, from anterior to posterior, in Human CS9 embryo data. The graphs below show the spatial distribution of neural (green), somites (yellow), presomitic mesoderm (PSM, blue) and neuromesodermal prgenitors (NMP, red). The x axis is the relative position is z, from anterior to posterior in the tissue. The y axis represents mean expression (log-normalised). Genes are listed by steepness of expression gradient.

Tissue reference for expression maps

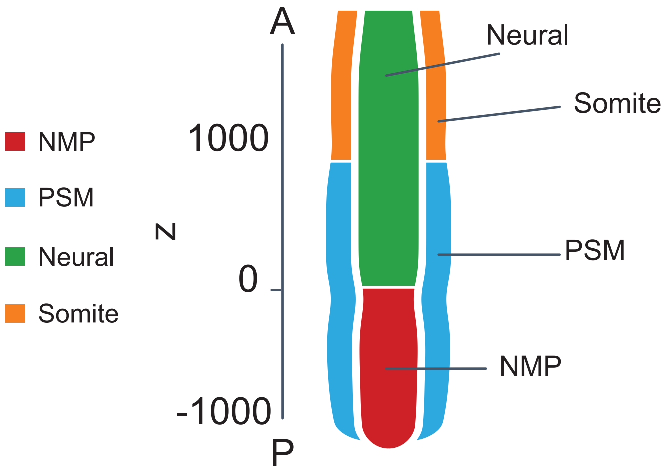

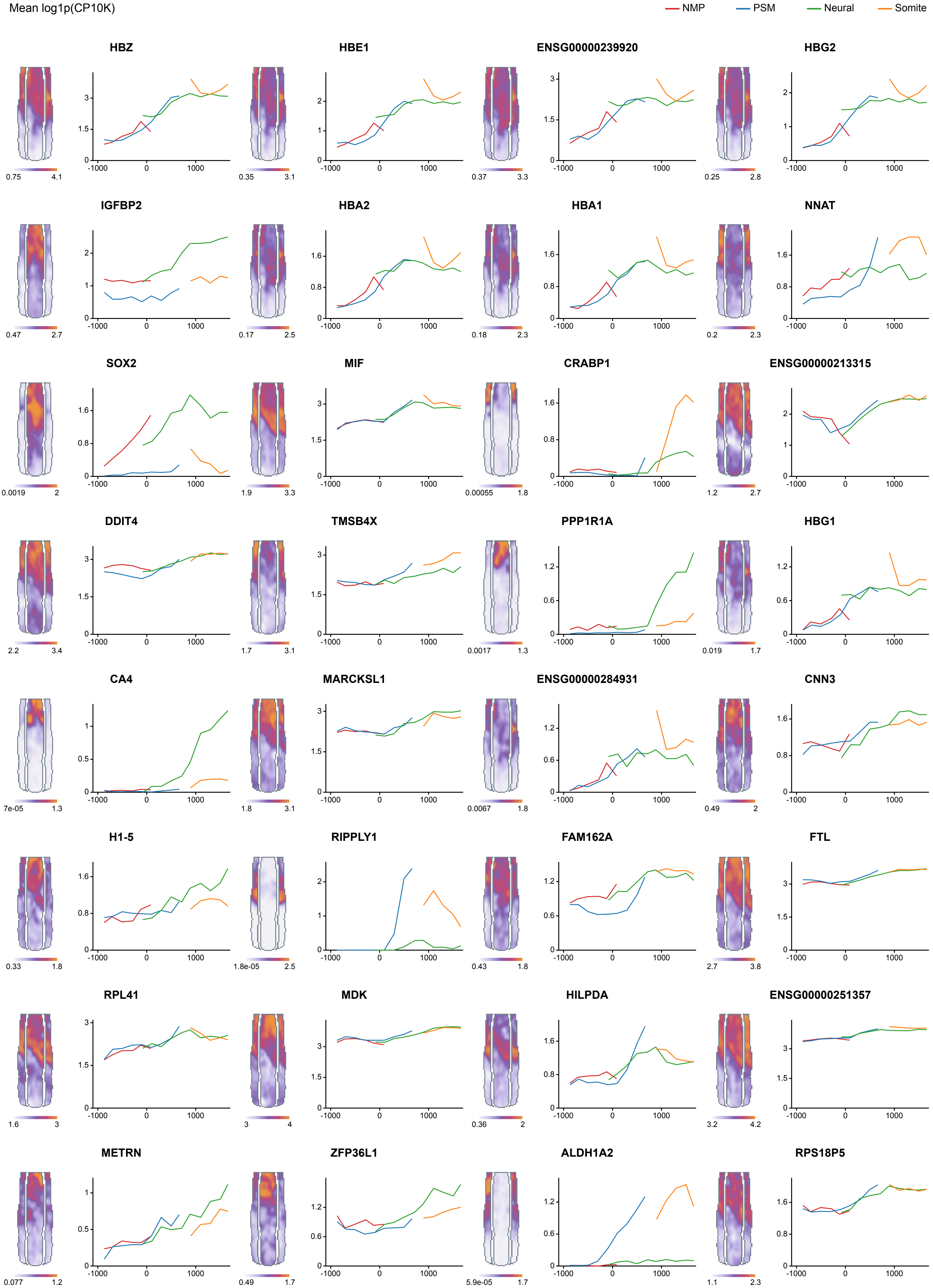

Mean log1p(CP10K)
NMP
PSM
Neural
Somite
HBZ
0 1.5 3
-1000 0 1000
0.75 4.1
HBE1
0 1 2
-1000 0 1000
0.35 3.1
ENSG00000239920
0 1.5 3
-1000 0 1000
0.37 3.3
HBG2
0 1 2
-1000 0 1000
0.25 2.8
IGFBP2
0 1 2
-1000 0 1000
0.47 2.7
HBA2
0 0.8 1.6
-1000 0 1000
0.17 2.5
HBA1
0 0.8 1.6
-1000 0 1000
0.18 2.3
NNAT
0 0.8 1.6
-1000 0 1000
0.2 2.3
SOX2
0 0.8 1.6
-1000 0 1000
0.0019 2
MIF
0 1.5 3
-1000 0 1000
1.9 3.3
CRABP1
0 0.8 1.6
-1000 0 1000
0.00055 1.8
ENSG00000213315
0 1 2
-1000 0 1000
1.2 2.7
DDIT4
0 1.5 3
-1000 0 1000
2.2 3.4
TMSB4X
0 1.5 3
-1000 0 1000
1.7 3.1
PPP1R1A
0 0.6 1.2
-1000 0 1000
0.0017 1.3
HBG1
0 0.6 1.2
-1000 0 1000
0.019 1.7
CA4
0 0.5 1
-1000 0 1000
7e-05 1.3
MARCKSL1
0 1.5 3
-1000 0 1000
1.8 3.1
ENSG00000284931
0 0.6 1.2
-1000 0 1000
0.0067 1.8
CNN3
0 0.8 1.6
-1000 0 1000
0.49 2
H1-5
0 0.8 1.6
-1000 0 1000
0.33 1.8
RIPPLY1
0 1 2
-1000 0 1000
1.8e-05 2.5
FAM162A
0 0.6 1.2
-1000 0 1000
0.43 1.8
FTL
0 1.5 3
-1000 0 1000
2.7 3.8
RPL41
0 1.5 3
-1000 0 1000
1.6 3
MDK
0 1.5 3
-1000 0 1000
3 4
HILPDA
0 0.8 1.6
-1000 0 1000
0.36 2
ENSG00000251357
0 1.5 3
-1000 0 1000
3.2 4.2
METRN
0 0.5 1
-1000 0 1000
0.077 1.2
ZFP36L1
0 0.6 1.2
-1000 0 1000
0.49 1.7
ALDH1A2
0 0.6 1.2
-1000 0 1000
5.9e-05 1.7
RPS18P5
0 0.8 1.6
-1000 0 1000
1.1 2.3

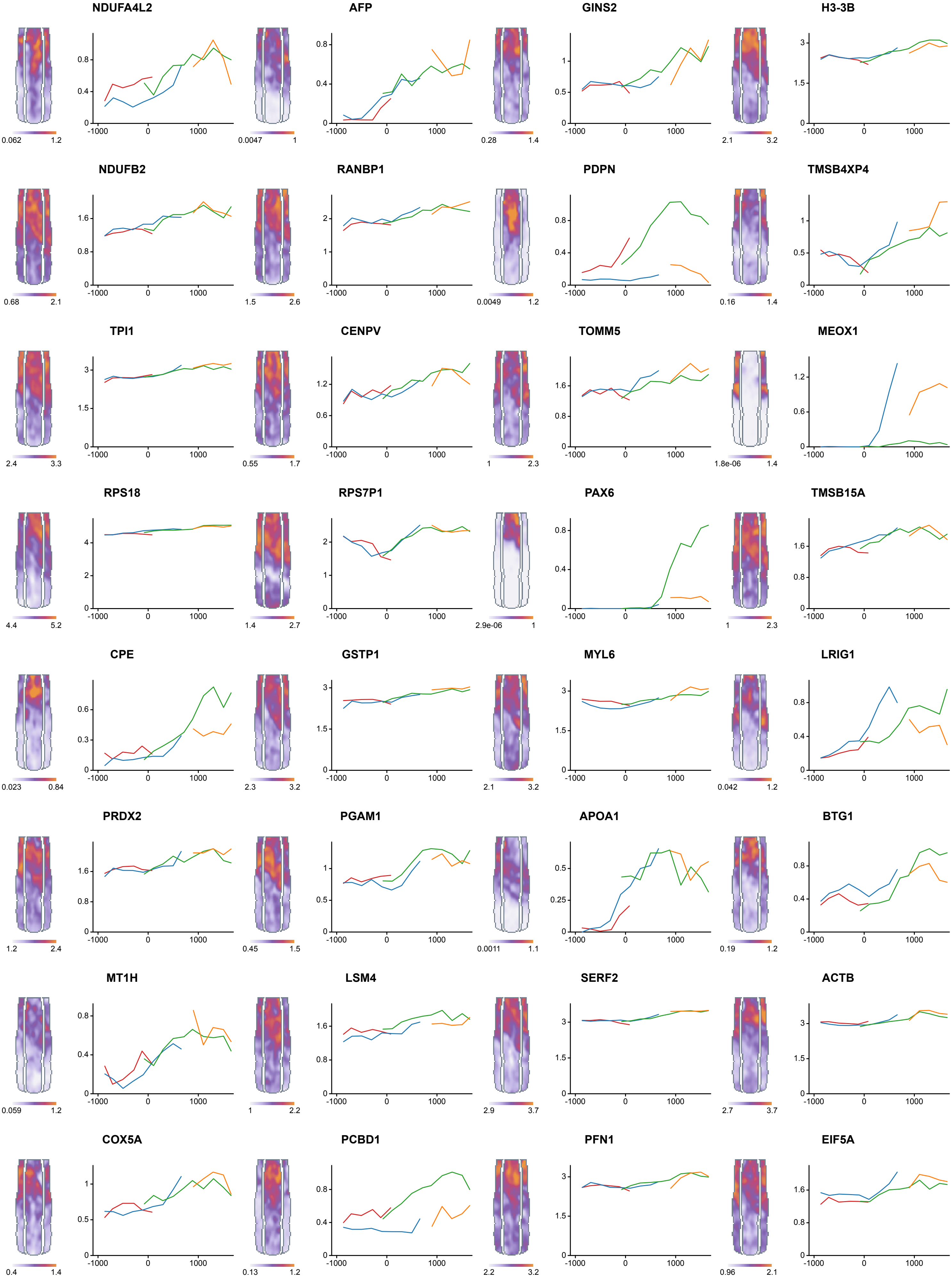

NDUFA4L2
0.8 0.4 0
-1000 0 1000
0.062 1.2
AFP
0.8 0.4 0
-1000 0 1000
0.0047 1
GINS2
1 0.5 0
-1000 0 1000
0.28 1.4
H3-3B
3 1.5 0
-1000 0 1000
2.1 3.2
NDUFB2
1.6 0.8 0
-1000 0 1000
0.68 2.1
RANBP1
2 1 0
-1000 0 1000
1.5 2.6
PDPN
0.8 0.4 0
-1000 0 1000
0.0049 1.2
TMSB4XP4
1 0.5 0
-1000 0 1000
0.16 1.4
TPI1
3 1.5 0
-1000 0 1000
2.4 3.3
CENPV
1.2 0.6 0
-1000 0 1000
0.55 1.7
TOMM5
1.6 0.8 0
-1000 0 1000
1 2.3
MEOX1
1.2 0.6 0
-1000 0 1000
1.8e-06 1.4
RPS18
4 2 0
-1000 0 1000
4.4 5.2
RPS7P1
2 1 0
-1000 0 1000
1.4 2.7
PAX6
0.8 0.4 0
-1000 0 1000
2.9e-06 1
TMSB15A
1.6 0.8 0
-1000 0 1000
1 2.3
CPE
0.6 0.3 0
-1000 0 1000
0.023 0.84
GSTP1
3 1.5 0
-1000 0 1000
2.3 3.2
MYL6
3 1.5 0
-1000 0 1000
2.1 3.2
LRIG1
0.8 0.4 0
-1000 0 1000
0.042 1.2
PRDX2
1.6 0.8 0
-1000 0 1000
1.2 2.4
PGAM1
1 0.5 0
-1000 0 1000
0.45 1.5
APOA1
0.5 0.25 0
-1000 0 1000
0.0011 1.1
BTG1
0.8 0.4 0
-1000 0 1000
0.19 1.2
MT1H
0.8 0.4 0
-1000 0 1000
0.059 1.2
LSM4
1.6 0.8 0
-1000 0 1000
1 2.2
SERF2
3 1.5 0
-1000 0 1000
2.9 3.7
ACTB
3 1.5 0
-1000 0 1000
2.7 3.7
COX5A
1 0.5 0
-1000 0 1000
0.4 1.4
PCBD1
0.8 0.4 0
-1000 0 1000
0.13 1.2
PFN1
3 1.5 0
-1000 0 1000
2.2 3.2
EIF5A
1.6 0.8 0
-1000 0 1000
0.96 2.1

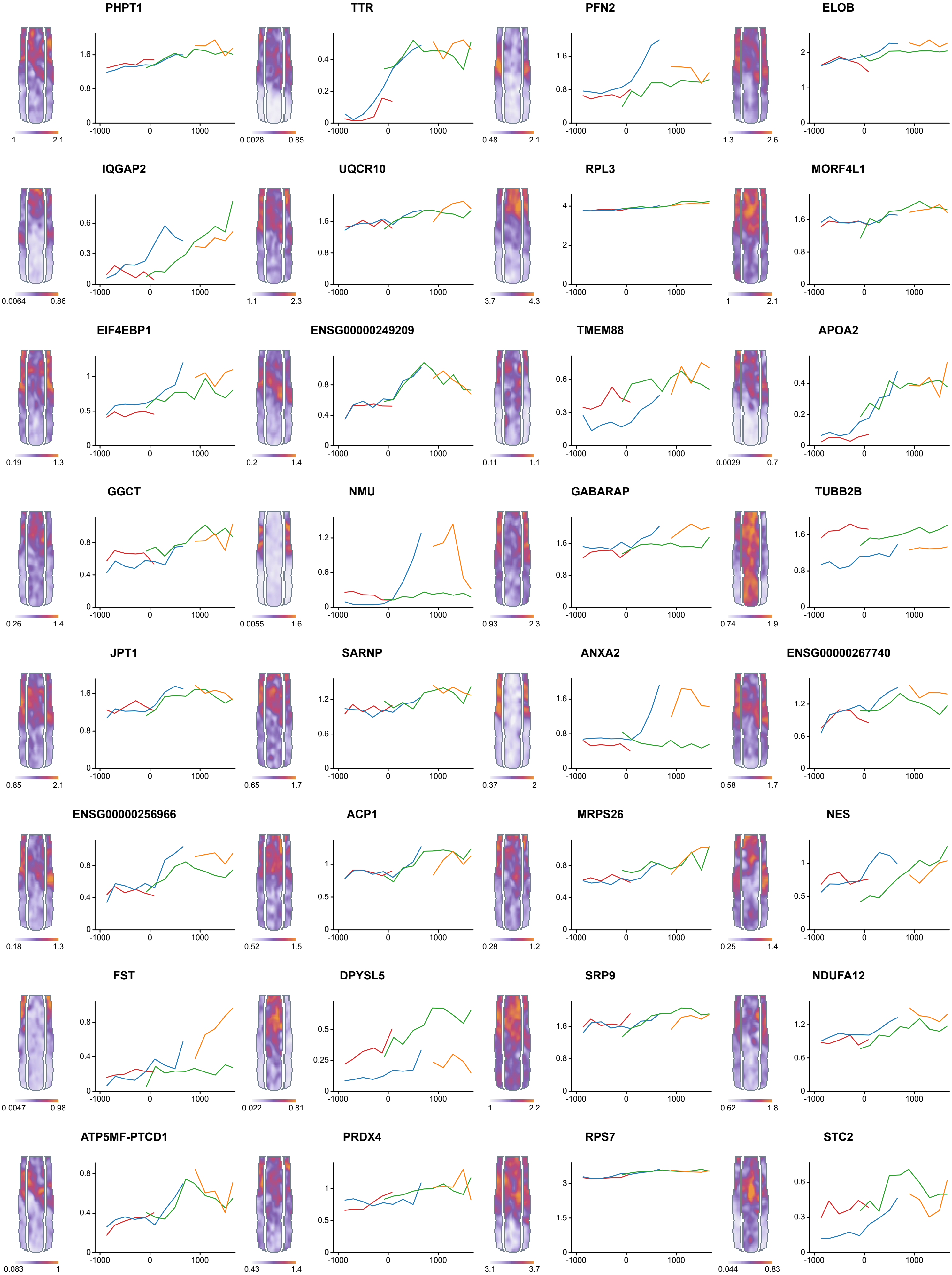

PHPT1
0 0.8 1.6
-1000 0 1000
1 2.1
TTR
0 0.2 0.4
-1000 0 1000
0.0028 0.85
PFN2
0 0.8 1.6
-1000 0 1000
0.48 2.1
ELOB
0 1 2
-1000 0 1000
1.3 2.6
IQGAP2
0 0.3 0.6
-1000 0 1000
0.0064 0.86
UQCR10
0 0.8 1.6
-1000 0 1000
1.1 2.3
RPL3
0 2 4
-1000 0 1000
3.7 4.3
MORF4L1
0 0.8 1.6
-1000 0 1000
1 2.1
EIF4EBP1
0 0.5 1
-1000 0 1000
0.19 1.3
ENSG00000249209
0 0.4 0.8
-1000 0 1000
0.2 1.4
TMEM88
0 0.3 0.6
-1000 0 1000
0.11 1.1
APOA2
0 0.2 0.4
-1000 0 1000
0.0029 0.7
GGCT
0 0.4 0.8
-1000 0 1000
0.26 1.4
NMU
0 0.6 1.2
-1000 0 1000
0.0055 1.6
GABARAP
0 0.8 1.6
-1000 0 1000
0.93 2.3
TUBB2B
0 0.8 1.6
-1000 0 1000
0.74 1.9
JPT1
0 0.8 1.6
-1000 0 1000
0.85 2.1
SARNP
0 0.6 1.2
-1000 0 1000
0.65 1.7
ANXA2
0 0.8 1.6
-1000 0 1000
0.37 2
ENSG00000267740
0 0.6 1.2
-1000 0 1000
0.58 1.7
ENSG00000256966
0 0.4 0.8
-1000 0 1000
0.18 1.3
ACP1
0 0.5 1
-1000 0 1000
0.52 1.5
MRPS26
0 0.4 0.8
-1000 0 1000
0.28 1.2
NES
0 0.5 1
-1000 0 1000
0.25 1.4
FST
0 0.4 0.8
-1000 0 1000
0.0047 0.98
DPYSL5
0 0.25 0.5
-1000 0 1000
0.022 0.81
SRP9
0 0.8 1.6
-1000 0 1000
1 2.2
NDUFA12
0 0.6 1.2
-1000 0 1000
0.62 1.8
ATP5MF-PTCD1
0 0.4 0.8
-1000 0 1000
0.083 1
PRDX4
0 0.5 1
-1000 0 1000
0.43 1.4
RPS7
0 1.5 3
-1000 0 1000
3.1 3.7
STC2
0 0.3 0.6
-1000 0 1000
0.044 0.83

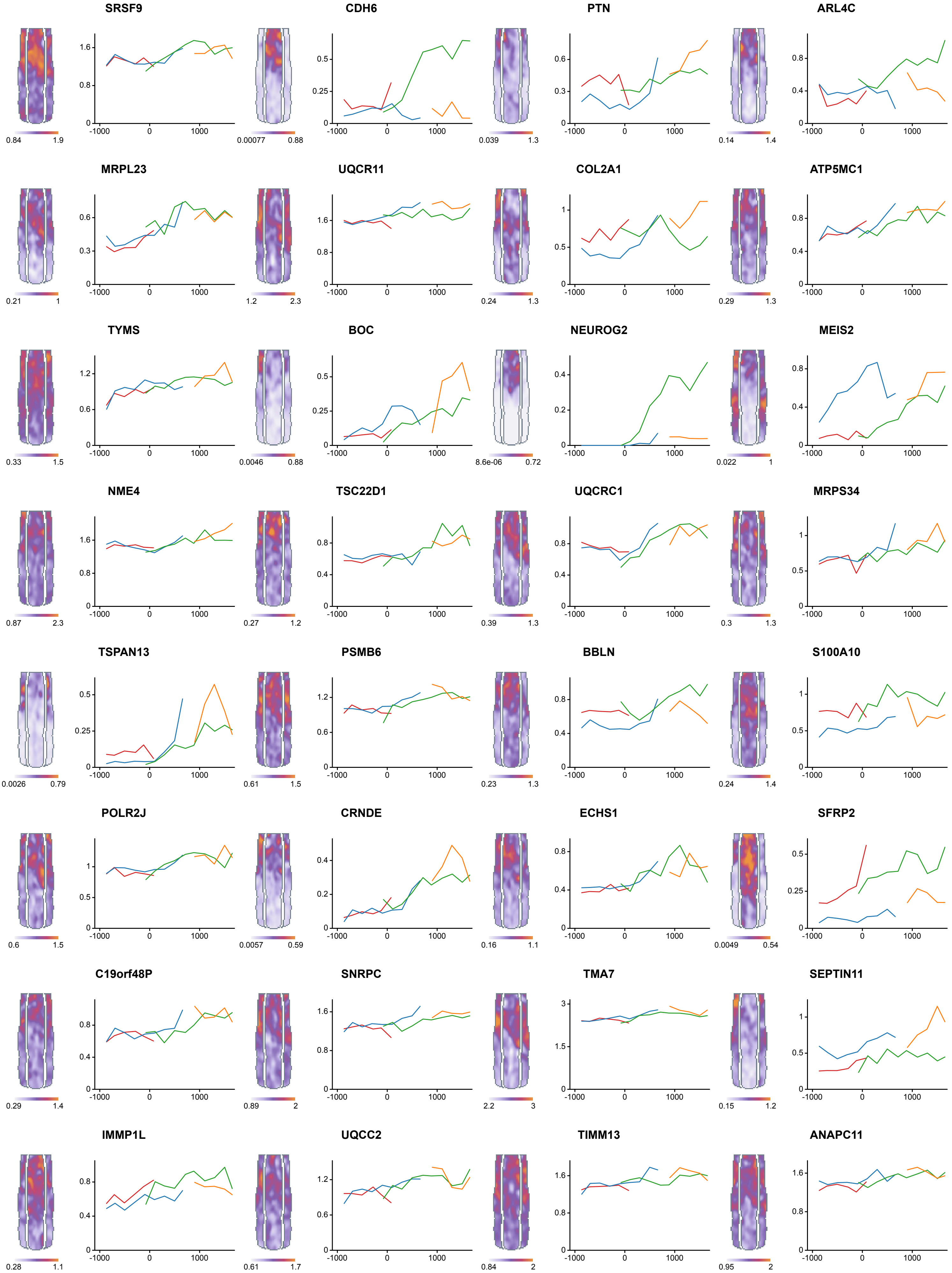

SRSF9
0.84 1.9
0 0.8 1.6
-1000 0 1000
CDH6
0.00077 0.88
0 0.25 0.5
-1000 0 1000
PTN
0.039 1.3
0 0.3 0.6
-1000 0 1000
ARL4C
0.14 1.4
0 0.4 0.8
-1000 0 1000
MRPL23
0.21 1
0 0.3 0.6
-1000 0 1000
UQCR11
1.2 2.3
0 0.8 1.6
-1000 0 1000
COL2A1
0.24 1.3
0 0.5 1
-1000 0 1000
ATP5MC1
0.29 1.3
0 0.4 0.8
-1000 0 1000
TYMS
0.33 1.5
0 0.6 1.2
-1000 0 1000
BOC
0.0046 0.88
0 0.25 0.5
-1000 0 1000
NEUROG2
8.6e-06 0.72
0 0.2 0.4
-1000 0 1000
MEIS2
0.022 1
0 0.4 0.8
-1000 0 1000
NME4
0.87 2.3
0 0.8 1.6
-1000 0 1000
TSC22D1
0.27 1.2
0 0.4 0.8
-1000 0 1000
UQCRC1
0.39 1.3
0 0.4 0.8
-1000 0 1000
MRPS34
0.3 1.3
0 0.5 1
-1000 0 1000
TSPAN13
0.0026 0.79
0 0.25 0.5
-1000 0 1000
PSMB6
0.61 1.5
0 0.6 1.2
-1000 0 1000
BBLN
0.23 1.3
0 0.4 0.8
-1000 0 1000
S100A10
0.24 1.4
0 0.5 1
-1000 0 1000
POLR2J
0.6 1.5
0 0.5 1
-1000 0 1000
CRNDE
0.0057 0.59
0 0.2 0.4
-1000 0 1000
ECHS1
0.16 1.1
0 0.4 0.8
-1000 0 1000
SFRP2
0.0049 0.54
0 0.25 0.5
-1000 0 1000
C19orf48P
0.29 1.4
0 0.4 0.8
-1000 0 1000
SNRPC
0.89 2
0 0.8 1.6
-1000 0 1000
TMA7
2.2 3
0 1.5 3
-1000 0 1000
SEPTIN11
0.15 1.2
0 0.5 1
-1000 0 1000
IMMP1L
0.28 1.1
0 0.4 0.8
-1000 0 1000
UQCC2
0.61 1.7
0 0.6 1.2
-1000 0 1000
TIMM13
0.84 2
0 0.8 1.6
-1000 0 1000
ANAPC11
0.95 2
0 0.8 1.6
-1000 0 1000

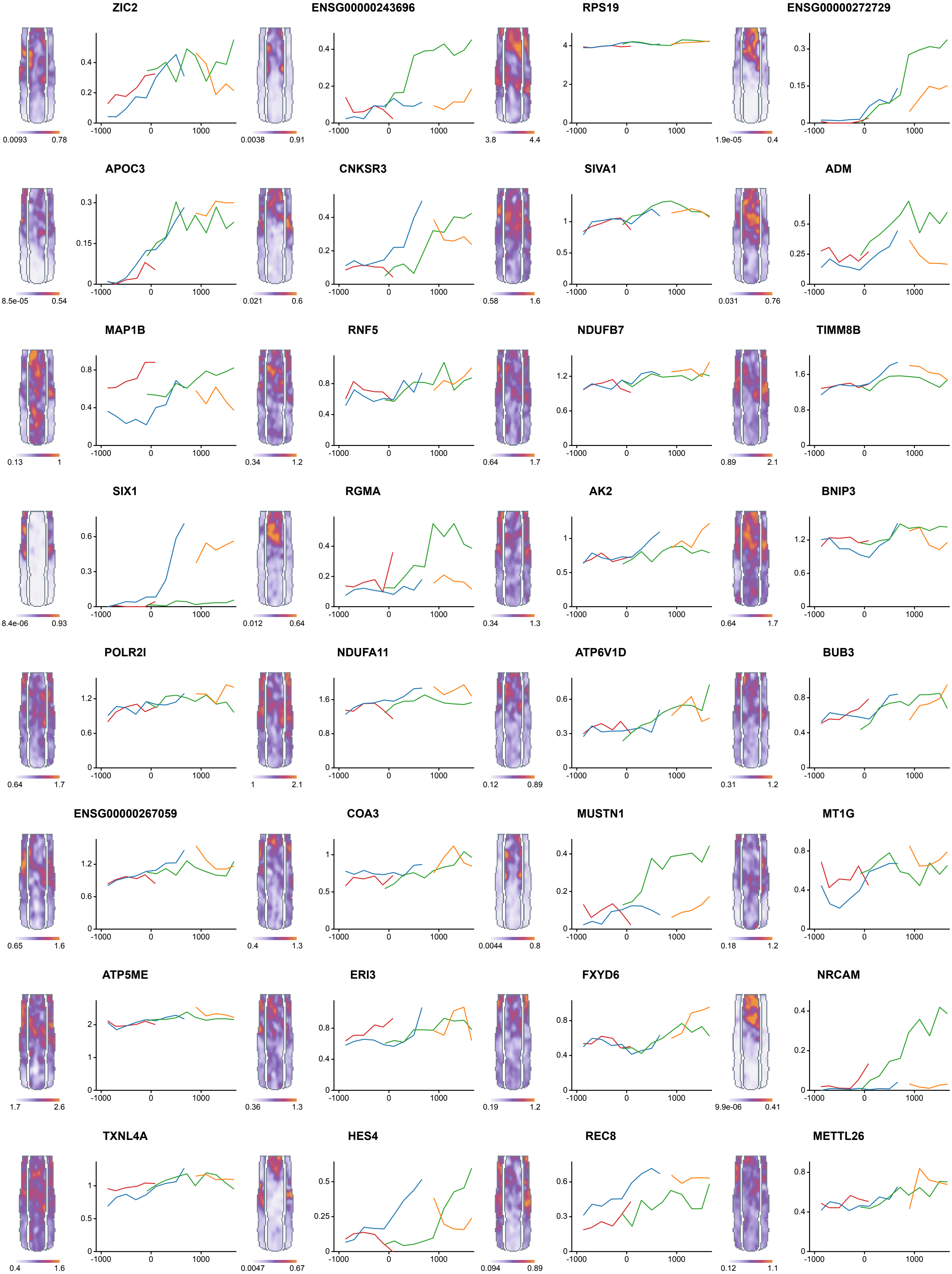

ZIC2
0 0.2 0.4
-1000 0 1000
0.0093 0.78
ENSG00000243696
0 0.2 0.4
-1000 0 1000
0.0038 0.91
RPS19
0 2 4
-1000 0 1000
3.8 4.4
ENSG00000272729
0 0.15 0.3
-1000 0 1000
1.9e-05 0.4
APOC3
0 0.15 0.3
-1000 0 1000
8.5e-05 0.54
CNKSR3
0 0.2 0.4
-1000 0 1000
0.021 0.6
SIVA1
0 0.5 1
-1000 0 1000
0.58 1.6
ADM
0 0.25 0.5
-1000 0 1000
0.031 0.76
MAP1B
0 0.4 0.8
-1000 0 1000
0.13 1
RNF5
0 0.4 0.8
-1000 0 1000
0.34 1.2
NDUFB7
0 0.6 1.2
-1000 0 1000
0.64 1.7
TIMM8B
0 0.8 1.6
-1000 0 1000
0.89 2.1
SIX1
0 0.3 0.6
-1000 0 1000
8.4e-06 0.93
RGMA
0 0.2 0.4
-1000 0 1000
0.012 0.64
AK2
0 0.5 1
-1000 0 1000
0.34 1.3
BNIP3
0 0.6 1.2
-1000 0 1000
0.64 1.7
POLR2I
0 0.6 1.2
-1000 0 1000
0.64 1.7
NDUFA11
0 0.8 1.6
-1000 0 1000
1 2.1
ATP6V1D
0 0.3 0.6
-1000 0 1000
0.12 0.89
BUB3
0 0.4 0.8
-1000 0 1000
0.31 1.2
ENSG00000267059
0 0.6 1.2
-1000 0 1000
0.65 1.6
COA3
0 0.5 1
-1000 0 1000
0.4 1.3
MUSTN1
0 0.2 0.4
-1000 0 1000
0.0044 0.8
MT1G
0 0.4 0.8
-1000 0 1000
0.18 1.2
ATP5ME
0 1 2
-1000 0 1000
1.7 2.6
ERI3
0 0.4 0.8
-1000 0 1000
0.36 1.3
FXYD6
0 0.4 0.8
-1000 0 1000
0.19 1.2
NRCAM
0 0.2 0.4
-1000 0 1000
9.9e-06 0.41
TXNL4A
0 0.5 1
-1000 0 1000
0.4 1.6
HES4
0 0.25 0.5
-1000 0 1000
0.0047 0.67
REC8
0 0.3 0.6
-1000 0 1000
0.094 0.89
METTL26
0 0.4 0.8
-1000 0 1000
0.12 1.1

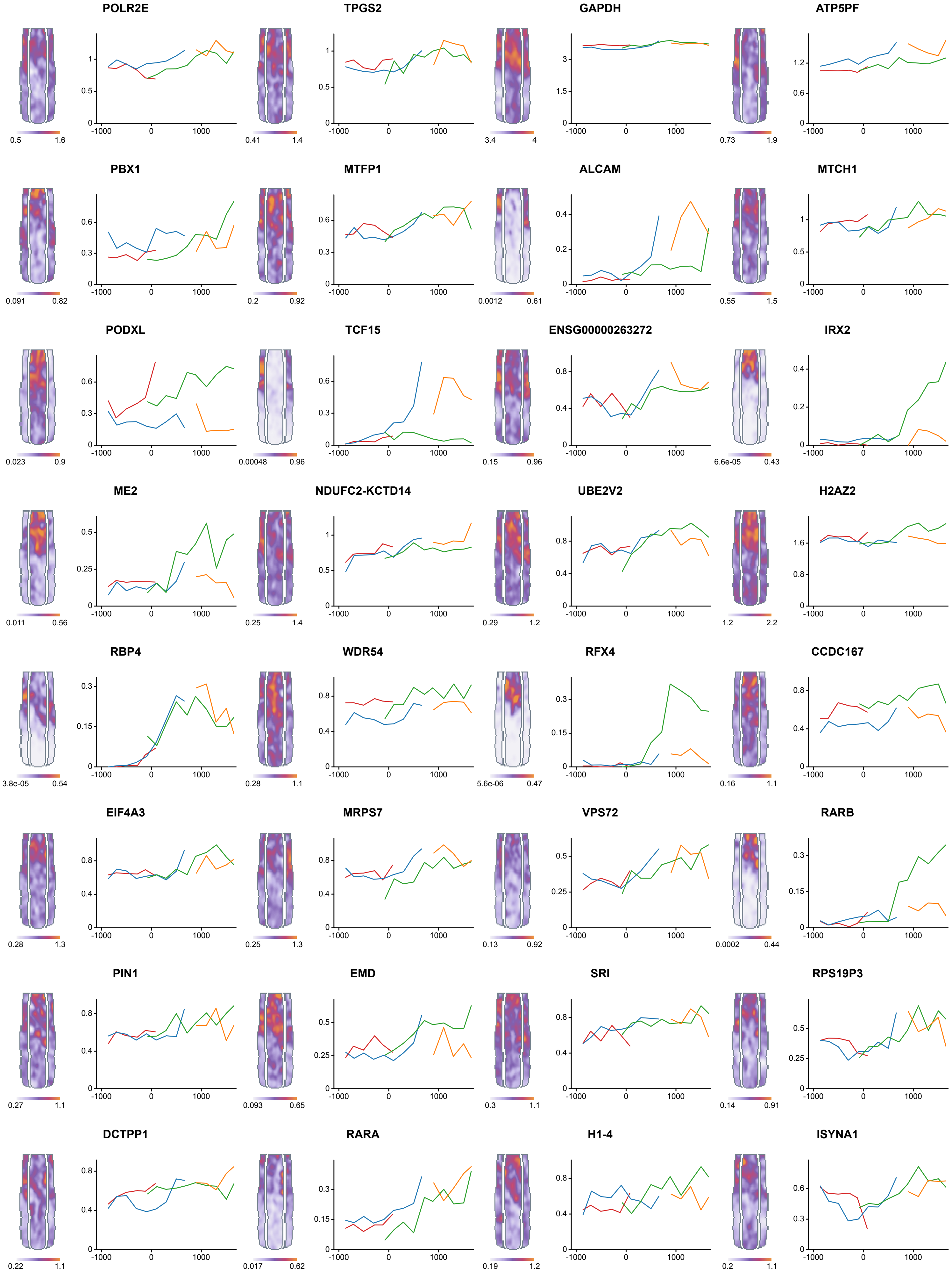

POLR2E
0 0.5 1
-1000 0 1000
0.5 1.6
TPGS2
0 0.5 1
-1000 0 1000
0.41 1.4
GAPDH
0 1.5 3
-1000 0 1000
3.4 4
ATP5PF
0 0.6 1.2
-1000 0 1000
0.73 1.9
PBX1
0 0.3 0.6
-1000 0 1000
0.091 0.82
MTFP1
0 0.3 0.6
-1000 0 1000
0.2 0.92
ALCAM
0 0.2 0.4
-1000 0 1000
0.0012 0.61
MTCH1
0 0.5 1
-1000 0 1000
0.55 1.5
PODXL
0 0.3 0.6
-1000 0 1000
0.023 0.9
TCF15
0 0.3 0.6
-1000 0 1000
0.00048 0.96
ENSG00000263272
0 0.4 0.8
-1000 0 1000
0.15 0.96
IRX2
0 0.2 0.4
-1000 0 1000
6.6e-05 0.43
ME2
0 0.25 0.5
-1000 0 1000
0.011 0.56
NDUFC2-KCTD14
0 0.5 1
-1000 0 1000
0.25 1.4
UBE2V2
0 0.4 0.8
-1000 0 1000
0.29 1.2
H2AZ2
0 0.8 1.6
-1000 0 1000
1.2 2.2
RBP4
0 0.15 0.3
-1000 0 1000
3.8e-05 0.54
WDR54
0 0.4 0.8
-1000 0 1000
0.28 1.1
RFX4
0 0.15 0.3
-1000 0 1000
5.6e-06 0.47
CCDC167
0 0.4 0.8
-1000 0 1000
0.16 1.1
EIF4A3
0 0.4 0.8
-1000 0 1000
0.28 1.3
MRPS7
0 0.4 0.8
-1000 0 1000
0.25 1.3
VPS72
0 0.25 0.5
-1000 0 1000
0.13 0.92
RARB
0 0.15 0.3
-1000 0 1000
0.0002 0.44
PIN1
0 0.4 0.8
-1000 0 1000
0.27 1.1
EMD
0 0.25 0.5
-1000 0 1000
0.093 0.65
SRI
0 0.4 0.8
-1000 0 1000
0.3 1.1
RPS19P3
0 0.25 0.5
-1000 0 1000
0.14 0.91
DCTPP1
0 0.4 0.8
-1000 0 1000
0.22 1.1
RARA
0 0.15 0.3
-1000 0 1000
0.017 0.62
H1-4
0 0.4 0.8
-1000 0 1000
0.19 1.2
ISYNA1
0 0.3 0.6
-1000 0 1000
0.2 1.1

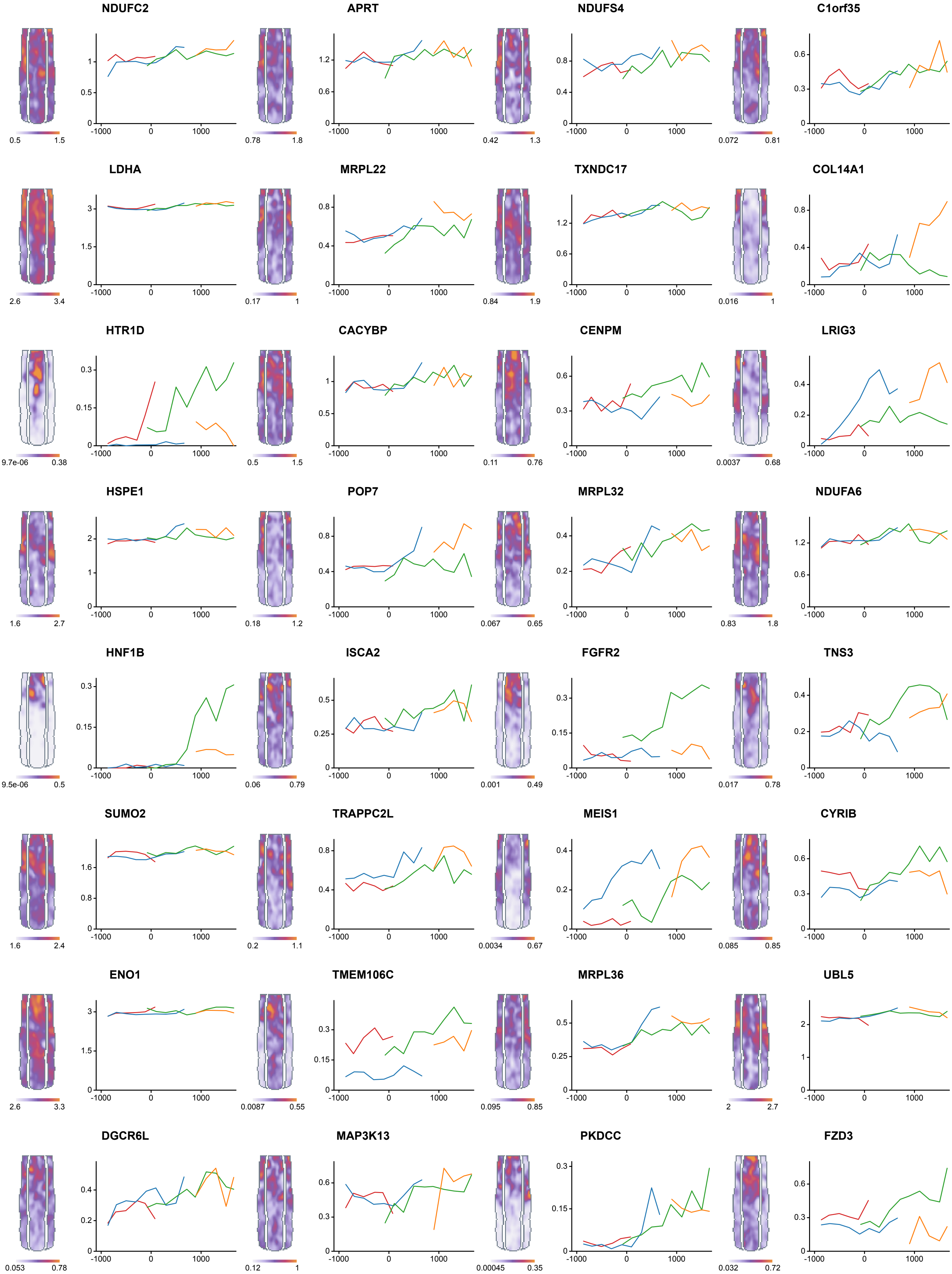

NDUFC2
0 0.5 1
-1000 0 1000
0.5 1.5
APRT
0 0.6 1.2
-1000 0 1000
0.78 1.8
NDUFS4
0 0.4 0.8
-1000 0 1000
0.42 1.3
C1orf35
0 0.3 0.6
-1000 0 1000
0.072 0.81
LDHA
0 1.5 3
-1000 0 1000
2.6 3.4
MRPL22
0 0.4 0.8
-1000 0 1000
0.17 1
TXNDC17
0 0.6 1.2
-1000 0 1000
0.84 1.9
COL14A1
0 0.4 0.8
-1000 0 1000
0.016 1
HTR1D
0 0.15 0.3
-1000 0 1000
9.7e-06 0.38
CACYBP
0 0.5 1
-1000 0 1000
0.5 1.5
CENPM
0 0.3 0.6
-1000 0 1000
0.11 0.76
LRIG3
0 0.2 0.4
-1000 0 1000
0.0037 0.68
HSPE1
0 1 2
-1000 0 1000
1.6 2.7
POP7
0 0.4 0.8
-1000 0 1000
0.18 1.2
MRPL32
0 0.2 0.4
-1000 0 1000
0.067 0.65
NDUFA6
0 0.6 1.2
-1000 0 1000
0.83 1.8
HNF1B
0 0.15 0.3
-1000 0 1000
9.5e-06 0.5
ISCA2
0 0.25 0.5
-1000 0 1000
0.06 0.79
FGFR2
0 0.15 0.3
-1000 0 1000
0.001 0.49
TNS3
0 0.2 0.4
-1000 0 1000
0.017 0.78
SUMO2
0 0.8 1.6
-1000 0 1000
1.6 2.4
TRAPPC2L
0 0.4 0.8
-1000 0 1000
0.2 1.1
MEIS1
0 0.2 0.4
-1000 0 1000
0.0034 0.67
CYRIB
0 0.3 0.6
-1000 0 1000
0.085 0.85
ENO1
0 1.5 3
-1000 0 1000
2.6 3.3
TMEM106C
0 0.15 0.3
-1000 0 1000
0.0087 0.55
MRPL36
0 0.25 0.5
-1000 0 1000
0.095 0.85
UBL5
0 1 2
-1000 0 1000
2 2.7
DGCR6L
0 0.2 0.4
-1000 0 1000
0.053 0.78
MAP3K13
0 0.3 0.6
-1000 0 1000
0.12 1
PKDCC
0 0.15 0.3
-1000 0 1000
0.00045 0.35
FZD3
0 0.3 0.6
-1000 0 1000
0.032 0.72

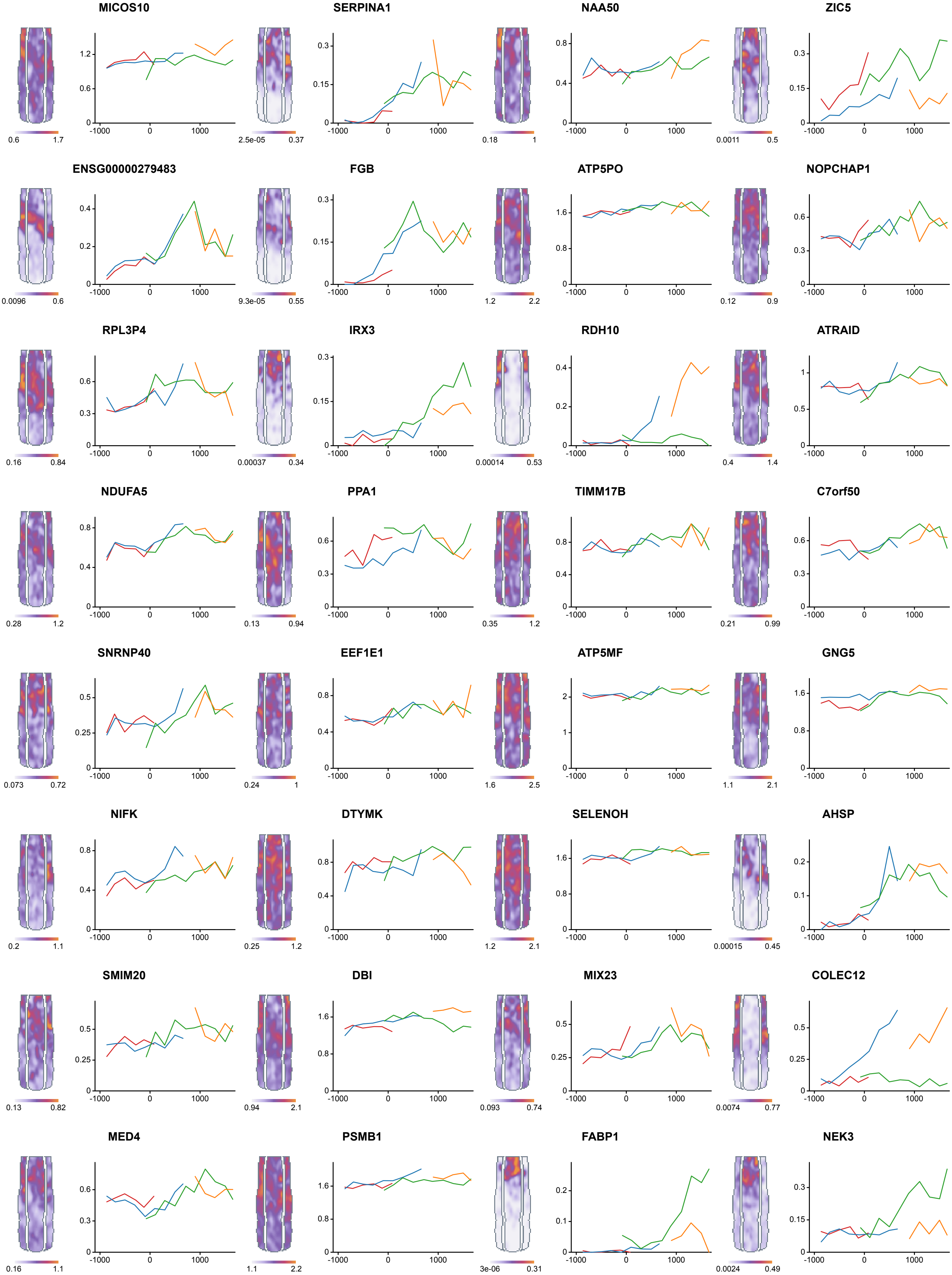

MICOS10
0 0.6 1.2
-1000 0 1000
0.6 1.7
SERPINA1
0 0.15 0.3
-1000 0 1000
2.5e-05 0.37
NAA50
0 0.4 0.8
-1000 0 1000
0.18 1
ZIC5
0 0.15 0.3
-1000 0 1000
0.0011 0.5
ENSG00000279483
0 0.2 0.4
-1000 0 1000
0.0096 0.6
FGB
0 0.15 0.3
-1000 0 1000
9.3e-05 0.55
ATP5PO
0 0.8 1.6
-1000 0 1000
1.2 2.2
NOPCHAP1
0 0.3 0.6
-1000 0 1000
0.12 0.9
RPL3P4
0 0.3 0.6
-1000 0 1000
0.16 0.84
IRX3
0 0.15 0.3
-1000 0 1000
0.00037 0.34
RDH10
0 0.2 0.4
-1000 0 1000
0.00014 0.53
ATRAID
0 0.5 1
-1000 0 1000
0.4 1.4
NDUFA5
0 0.4 0.8
-1000 0 1000
0.28 1.2
PPA1
0 0.3 0.6
-1000 0 1000
0.13 0.94
TIMM17B
0 0.4 0.8
-1000 0 1000
0.35 1.2
C7orf50
0 0.3 0.6
-1000 0 1000
0.21 0.99
SNRNP40
0 0.25 0.5
-1000 0 1000
0.073 0.72
EEF1E1
0 0.4 0.8
-1000 0 1000
0.24 1
ATP5MF
0 1 2
-1000 0 1000
1.6 2.5
GNG5
0 0.8 1.6
-1000 0 1000
1.1 2.1
NIFK
0 0.4 0.8
-1000 0 1000
0.2 1.1
DTYMK
0 0.4 0.8
-1000 0 1000
0.25 1.2
SELENOH
0 0.8 1.6
-1000 0 1000
1.2 2.1
AHSP
0 0.1 0.2
-1000 0 1000
0.00015 0.45
SMIM20
0 0.25 0.5
-1000 0 1000
0.13 0.82
DBI
0 0.8 1.6
-1000 0 1000
0.94 2.1
MIX23
0 0.25 0.5
-1000 0 1000
0.093 0.74
COLEC12
0 0.25 0.5
-1000 0 1000
0.0074 0.77
MED4
0 0.3 0.6
-1000 0 1000
0.16 1.1
PSMB1
0 0.8 1.6
-1000 0 1000
1.1 2.2
FABP1
0 0.1 0.2
-1000 0 1000
3e-06 0.31
NEK3
0 0.15 0.3
-1000 0 1000
0.0024 0.49

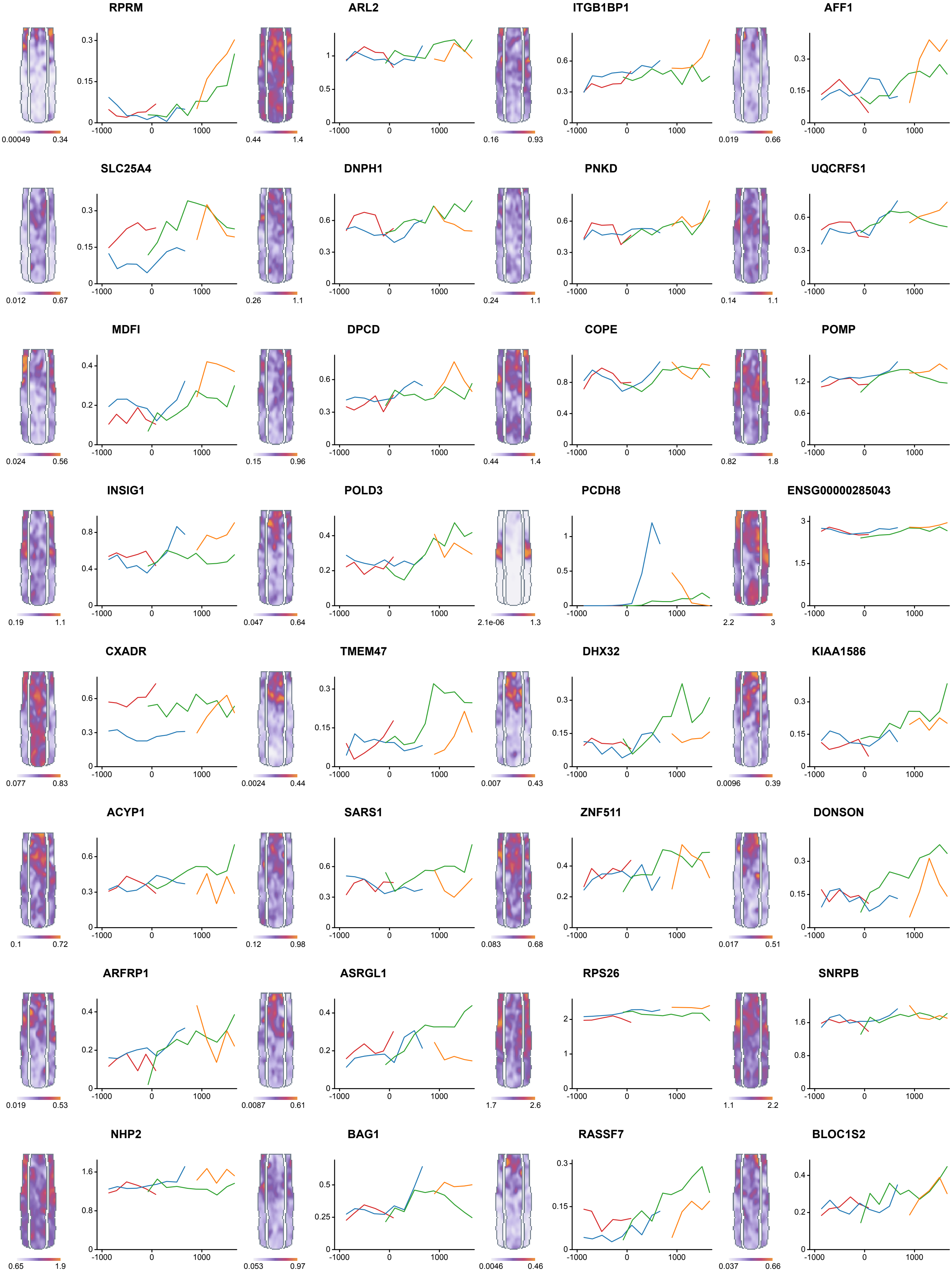

RPRM
0.3 0.15 0
-1000 0 1000
0.00049 0.34
ARL2
1 0.5 0
-1000 0 1000
0.44 1.4
ITGB1BP1
0.6 0.3 0
-1000 0 1000
0.16 0.93
AFF1
0.3 0.15 0
-1000 0 1000
0.019 0.66
SLC25A4
0.3 0.15 0
-1000 0 1000
0.012 0.67
DNPH1
0.6 0.3 0
-1000 0 1000
0.26 1.1
PNKD
0.6 0.3 0
-1000 0 1000
0.24 1.1
UQCRFS1
0.6 0.3 0
-1000 0 1000
0.14 1.1
MDFI
0.4 0.2 0
-1000 0 1000
0.024 0.56
DPCD
0.6 0.3 0
-1000 0 1000
0.15 0.96
COPE
0.8 0.4 0
-1000 0 1000
0.44 1.4
POMP
1.2 0.6 0
-1000 0 1000
0.82 1.8
INSIG1
0.8 0.4 0
-1000 0 1000
0.19 1.1
POLD3
0.4 0.2 0
-1000 0 1000
0.047 0.64
PCDH8
1 0.5 0
-1000 0 1000
2.1e-06 1.3
ENSG00000285043
3 1.5 0
-1000 0 1000
2.2 3
CXADR
0.6 0.3 0
-1000 0 1000
0.077 0.83
TMEM47
0.3 0.15 0
-1000 0 1000
0.0024 0.44
DHX32
0.3 0.15 0
-1000 0 1000
0.007 0.43
KIAA1586
0.3 0.15 0
-1000 0 1000
0.0096 0.39
ACYP1
0.6 0.3 0
-1000 0 1000
0.1 0.72
SARS1
0.6 0.3 0
-1000 0 1000
0.12 0.98
ZNF511
0.4 0.2 0
-1000 0 1000
0.083 0.68
DONSON
0.3 0.15 0
-1000 0 1000
0.017 0.51
ARFRP1
0.4 0.2 0
-1000 0 1000
0.019 0.53
ASRGL1
0.4 0.2 0
-1000 0 1000
0.0087 0.61
RPS26
2 1 0
-1000 0 1000
1.7 2.6
SNRPB
1.6 0.8 0
-1000 0 1000
1.1 2.2
NHP2
1.6 0.8 0
-1000 0 1000
0.65 1.9
BAG1
0.5 0.25 0
-1000 0 1000
0.053 0.97
RASSF7
0.3 0.15 0
-1000 0 1000
0.0046 0.46
BLOC1S2
0.4 0.2 0
-1000 0 1000
0.037 0.66

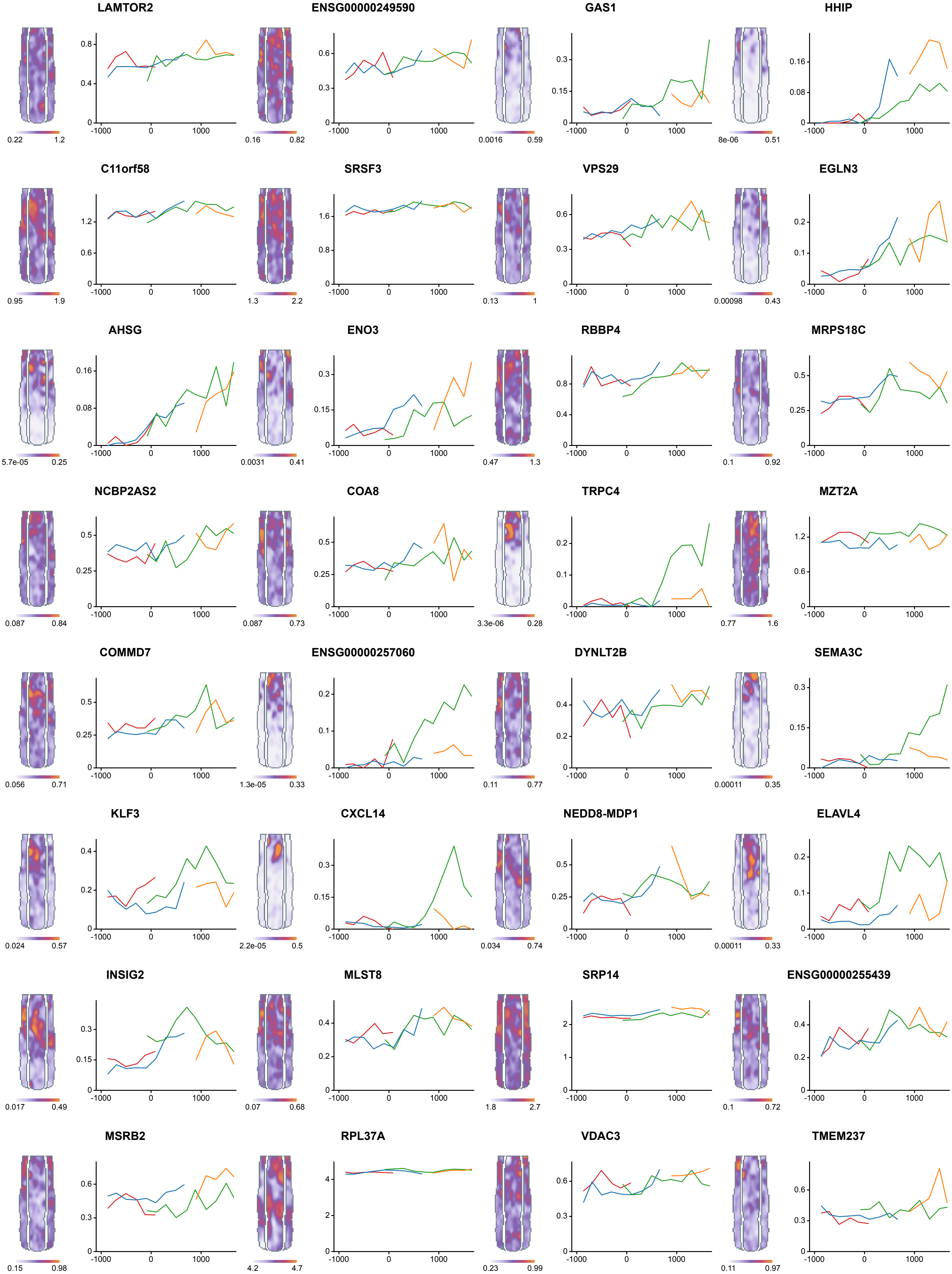

LAMTOR2
0.8
0.4
0
-1000 0 1000
0.22 1.2
ENSG00000249590
0.6
0.3
0
-1000 0 1000
0.16 0.82
GAS1
0.3
0.15
0
-1000 0 1000
0.0016 0.59
HHIP
0.16
0.08
0
-1000 0 1000
8e-06 0.51
C11orf58
1.2
0.6
0
-1000 0 1000
0.95 1.9
SRSF3
1.6
0.8
0
-1000 0 1000
1.3 2.2
VPS29
0.6
0.3
0
-1000 0 1000
0.13 1
EGLN3
0.2
0.1
0
-1000 0 1000
0.00098 0.43
AHSG
0.16
0.08
0
-1000 0 1000
5.7e-05 0.25
ENO3
0.3
0.15
0
-1000 0 1000
0.0031 0.41
RBBP4
0.8
0.4
0
-1000 0 1000
0.47 1.3
MRPS18C
0.5
0.25
0
-1000 0 1000
0.1 0.92
NCBP2AS2
0.5
0.25
0
-1000 0 1000
0.087 0.84
COA8
0.5
0.25
0
-1000 0 1000
0.087 0.73
TRPC4
0.2
0.1
0
-1000 0 1000
3.3e-06 0.28
MZT2A
1.2
0.6
0
-1000 0 1000
0.77 1.6
COMMD7
0.5
0.25
0
-1000 0 1000
0.056 0.71
ENSG00000257060
0.2
0.1
0
-1000 0 1000
1.3e-05 0.33
DYNLT2B
0.4
0.2
0
-1000 0 1000
0.11 0.77
SEMA3C
0.3
0.15
0
-1000 0 1000
0.00011 0.35
KLF3
0.4
0.2
0
-1000 0 1000
0.024 0.57
CXCL14
0.3
0.15
0
-1000 0 1000
2.2e-05 0.5
NEDD8-MDP1
0.5
0.25
0
-1000 0 1000
0.034 0.74
ELAVL4
0.2
0.1
0
-1000 0 1000
0.00011 0.33
INSIG2
0.3
0.15
0
-1000 0 1000
0.017 0.49
MLST8
0.4
0.2
0
-1000 0 1000
0.07 0.68
SRP14
2
1
0
-1000 0 1000
1.8 2.7
ENSG00000255439
0.4
0.2
0
-1000 0 1000
0.1 0.72
MSRB2
0.6
0.3
0
-1000 0 1000
0.15 0.98
RPL37A
4
2
0
-1000 0 1000
4.2 4.7
VDAC3
0.6
0.3
0
-1000 0 1000
0.23 0.99
TMEM237
0.6
0.3
0
-1000 0 1000
0.11 0.97

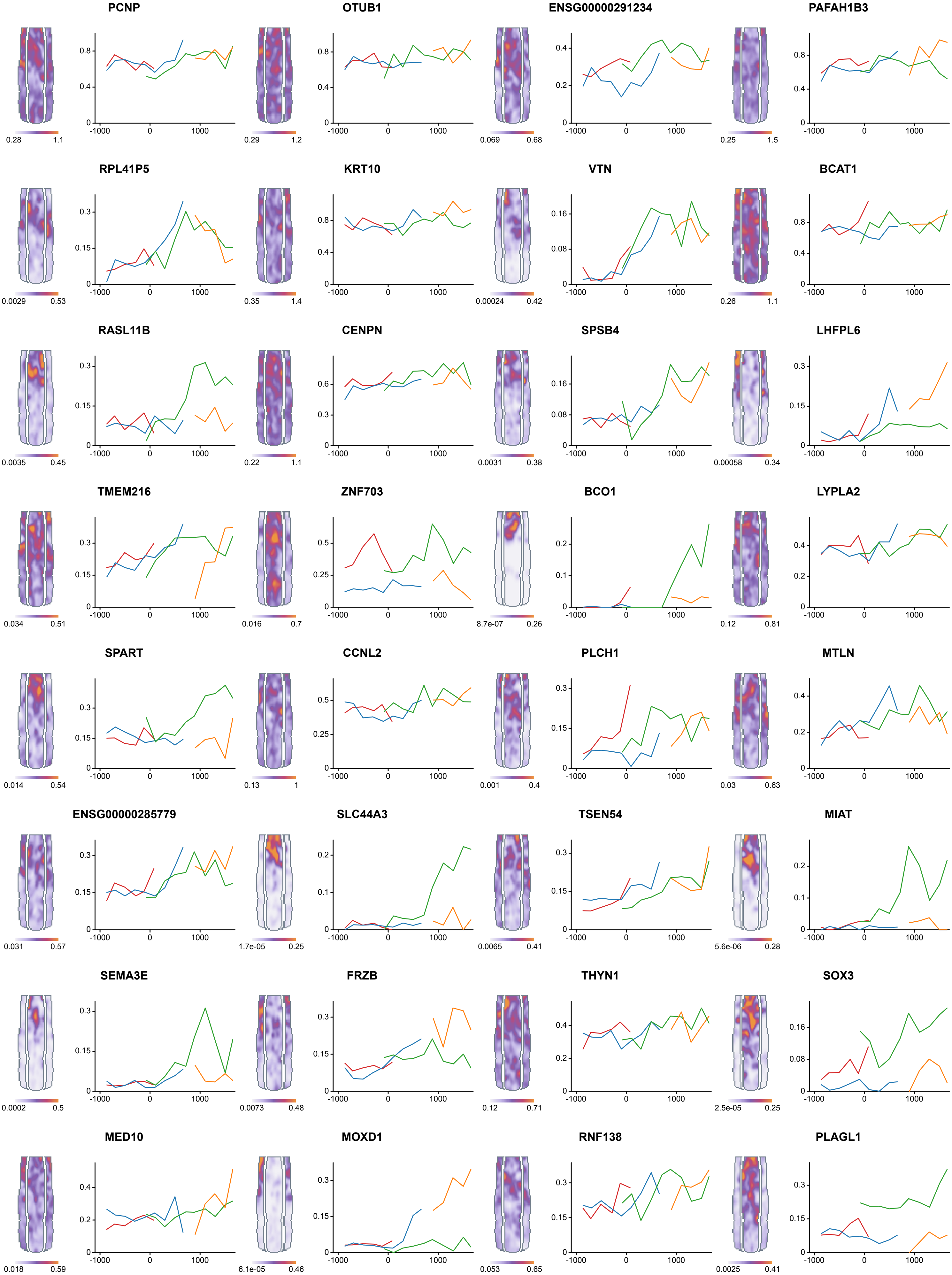

PCNP
0.8 0.4 0
-1000 0 1000
0.28 1.1
OTUB1
0.8 0.4 0
-1000 0 1000
0.29 1.2
ENSG00000291234
0.4 0.2 0
-1000 0 1000
0.069 0.68
PAFAH1B3
0.8 0.4 0
-1000 0 1000
0.25 1.5
RPL41P5
0.3 0.15 0
-1000 0 1000
0.0029 0.53
KRT10
0.8 0.4 0
-1000 0 1000
0.35 1.4
VTN
0.16 0.08 0
-1000 0 1000
0.00024 0.42
BCAT1
0.8 0.4 0
-1000 0 1000
0.26 1.1
RASL11B
0.3 0.15 0
-1000 0 1000
0.0035 0.45
CENPN
0.6 0.3 0
-1000 0 1000
0.22 1.1
SPSB4
0.16 0.08 0
-1000 0 1000
0.0031 0.38
LHFPL6
0.3 0.15 0
-1000 0 1000
0.00058 0.34
TMEM216
0.3 0.15 0
-1000 0 1000
0.034 0.51
ZNF703
0.5 0.25 0
-1000 0 1000
0.016 0.7
BCO1
0.2 0.1 0
-1000 0 1000
8.7e-07 0.26
LYPLA2
0.4 0.2 0
-1000 0 1000
0.12 0.81
SPART
0.3 0.15 0
-1000 0 1000
0.014 0.54
CCNL2
0.5 0.25 0
-1000 0 1000
0.13 1
PLCH1
0.3 0.15 0
-1000 0 1000
0.001 0.4
MTLN
0.4 0.2 0
-1000 0 1000
0.03 0.63
ENSG00000285779
0.3 0.15 0
-1000 0 1000
0.031 0.57
SLC44A3
0.2 0.1 0
-1000 0 1000
1.7e-05 0.25
TSEN54
0.3 0.15 0
-1000 0 1000
0.0065 0.41
MIAT
0.2 0.1 0
-1000 0 1000
5.6e-06 0.28
SEMA3E
0.3 0.15 0
-1000 0 1000
0.0002 0.5
FRZB
0.3 0.15 0
-1000 0 1000
0.0073 0.48
THYN1
0.4 0.2 0
-1000 0 1000
0.12 0.71
SOX3
0.16 0.08 0
-1000 0 1000
2.5e-05 0.25
MED10
0.4 0.2 0
-1000 0 1000
0.018 0.59
MOXD1
0.3 0.15 0
-1000 0 1000
6.1e-05 0.46
RNF138
0.3 0.15 0
-1000 0 1000
0.053 0.65
PLAGL1
0.3 0.15 0
-1000 0 1000
0.0025 0.41

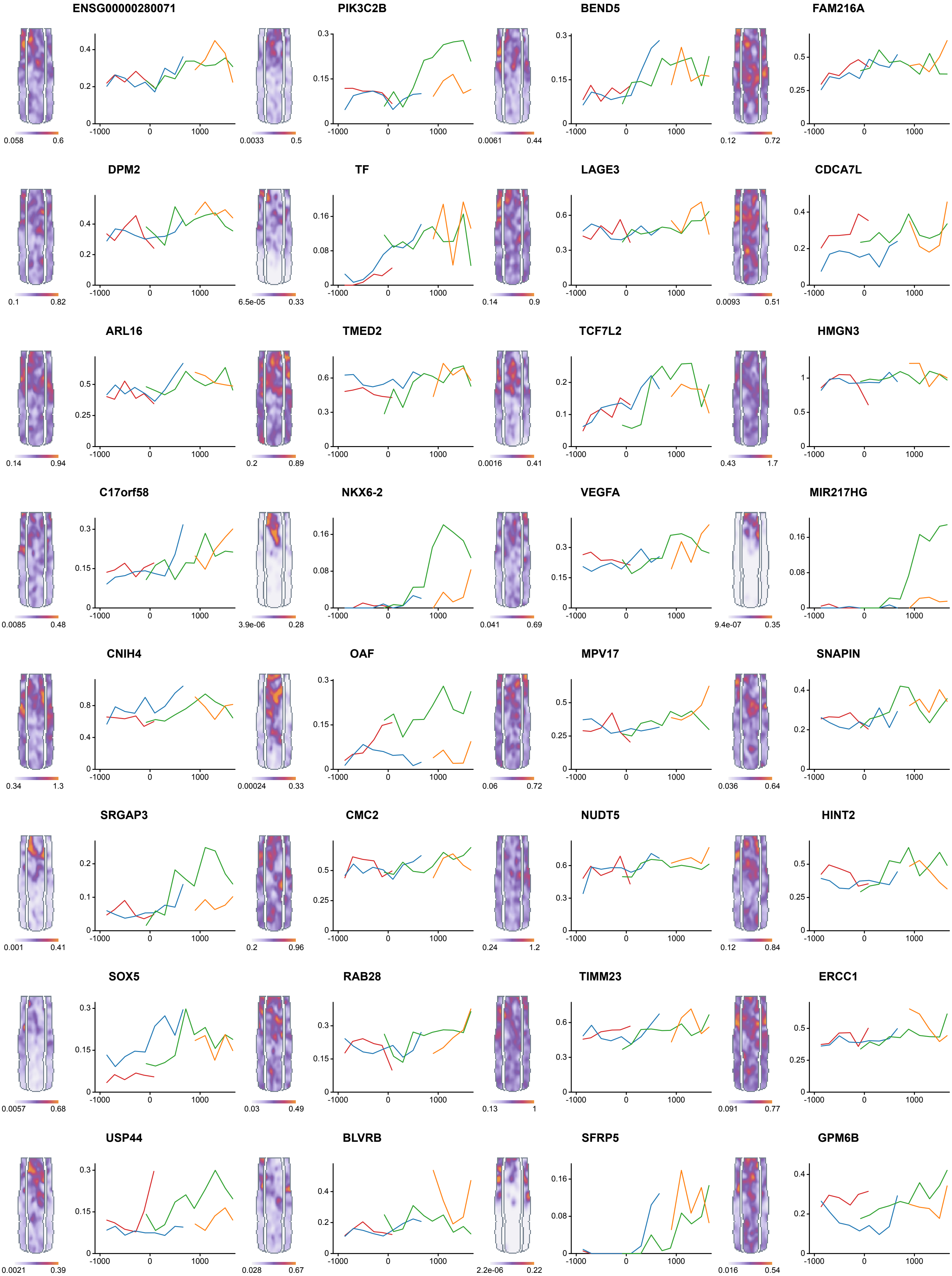

ENSG00000280071
0.4
0.2
0
-1000
0
1000
0.058
0.6
PIK3C2B
0.3
0.15
0
-1000
0
1000
0.0033
0.5
BEND5
0.3
0.15
0
-1000
0
1000
0.0061
0.44
FAM216A
0.5
0.25
0
-1000
0
1000
0.12
0.72
DPM2
0.4
0.2
0
-1000
0
1000
0.1
0.82
TF
0.16
0.08
0
-1000
0
1000
6.5e-05
0.33
LAGE3
0.6
0.3
0
-1000
0
1000
0.14
0.9
CDCA7L
0.4
0.2
0
-1000
0
1000
0.0093
0.51
ARL16
0.5
0.25
0
-1000
0
1000
0.14
0.94
TMED2
0.6
0.3
0
-1000
0
1000
0.2
0.89
TCF7L2
0.2
0.1
0
-1000
0
1000
0.0016
0.41
HMGN3
1
0.5
0
-1000
0
1000
0.43
1.7
C17orf58
0.3
0.15
0
-1000
0
1000
0.0085
0.48
NKX6-2
0.16
0.08
0
-1000
0
1000
3.9e-06
0.28
VEGFA
0.3
0.15
0
-1000
0
1000
0.041
0.69
MIR217HG
0.16
0.08
0
-1000
0
1000
9.4e-07
0.35
CNIH4
0.8
0.4
0
-1000
0
1000
0.34
1.3
OAF
0.3
0.15
0
-1000
0
1000
0.00024
0.33
MPV17
0.5
0.25
0
-1000
0
1000
0.06
0.72
SNAPIN
0.4
0.2
0
-1000
0
1000
0.036
0.64
SRGAP3
0.2
0.1
0
-1000
0
1000
0.001
0.41
CMC2
0.5
0.25
0
-1000
0
1000
0.2
0.96
NUDT5
0.6
0.3
0
-1000
0
1000
0.24
1.2
HINT2
0.5
0.25
0
-1000
0
1000
0.12
0.84
SOX5
0.3
0.15
0
-1000
0
1000
0.0057
0.68
RAB28
0.3
0.15
0
-1000
0
1000
0.03
0.49
TIMM23
0.6
0.3
0
-1000
0
1000
0.13
1
ERCC1
0.5
0.25
0
-1000
0
1000
0.091
0.77
USP44
0.3
0.15
0
-1000
0
1000
0.0021
0.39
BLVRB
0.4
0.2
0
-1000
0
1000
0.028
0.67
SFRP5
0.16
0.08
0
-1000
0
1000
2.2e-06
0.22
GPM6B
0.4
0.2
0
-1000
0
1000
0.016
0.54

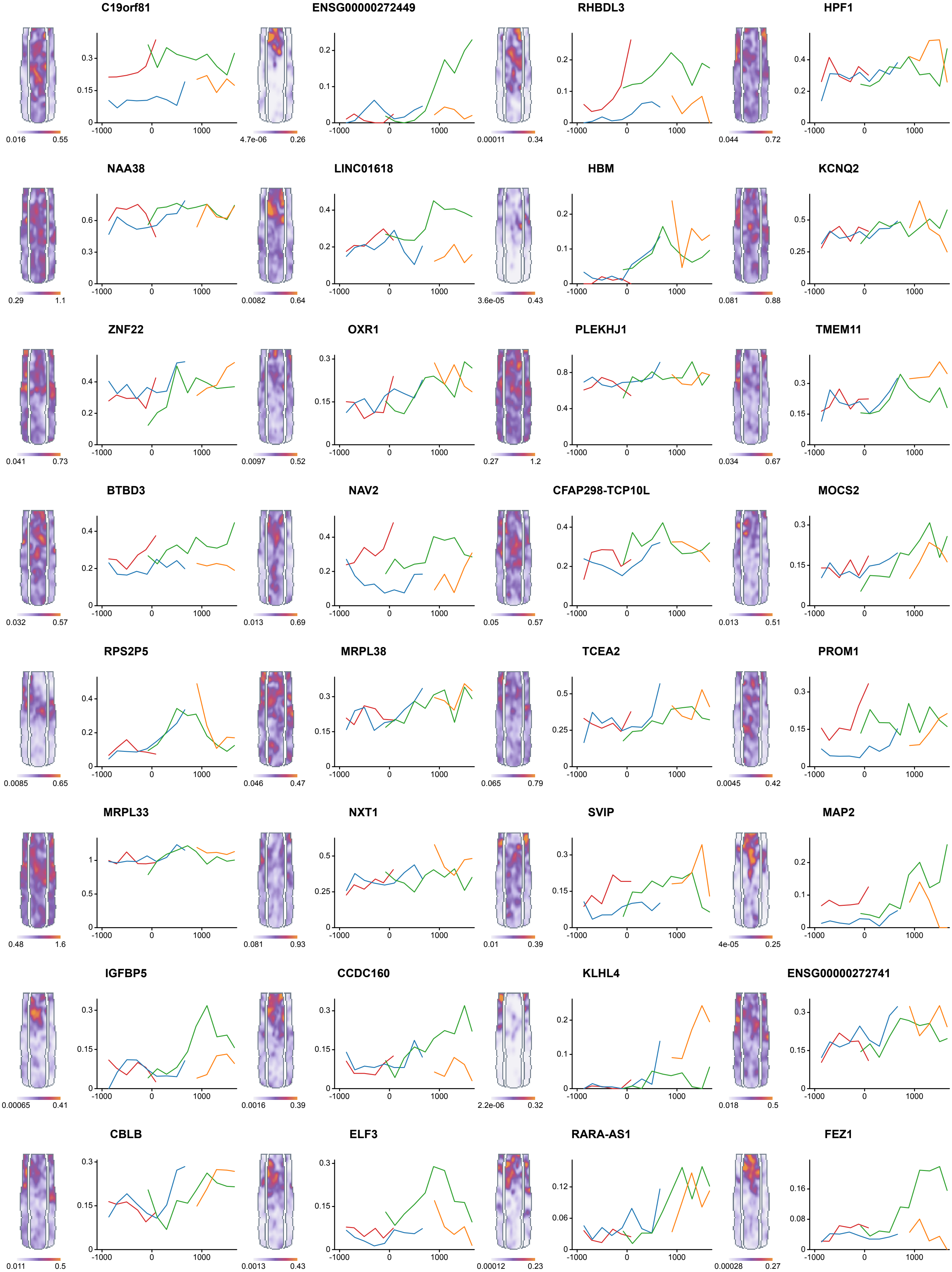

C19orf81
0.3 0.15 0
-1000 0 1000
0.016 0.55
ENSG00000272449
0.2 0.1 0
-1000 0 1000
4.7e-06 0.26
RHBDL3
0.2 0.1 0
-1000 0 1000
0.00011 0.34
HPF1
0.4 0.2 0
-1000 0 1000
0.044 0.72
NAA38
0.6 0.3 0
-1000 0 1000
0.29 1.1
LINC01618
0.4 0.2 0
-1000 0 1000
0.0082 0.64
HBM
0.2 0.1 0
-1000 0 1000
3.6e-05 0.43
KCNQ2
0.5 0.25 0
-1000 0 1000
0.081 0.88
ZNF22
0.4 0.2 0
-1000 0 1000
0.041 0.73
OXR1
0.3 0.15 0
-1000 0 1000
0.0097 0.52
PLEKHJ1
0.8 0.4 0
-1000 0 1000
0.27 1.2
TMEM11
0.3 0.15 0
-1000 0 1000
0.034 0.67
BTBD3
0.4 0.2 0
-1000 0 1000
0.032 0.57
NAV2
0.4 0.2 0
-1000 0 1000
0.013 0.69
CFAP298-TCP10L
0.4 0.2 0
-1000 0 1000
0.05 0.57
MOCS2
0.3 0.15 0
-1000 0 1000
0.013 0.51
RPS2P5
0.4 0.2 0
-1000 0 1000
0.0085 0.65
MRPL38
0.3 0.15 0
-1000 0 1000
0.046 0.47
TCEA2
0.5 0.25 0
-1000 0 1000
0.065 0.79
PROM1
0.3 0.15 0
-1000 0 1000
0.0045 0.42
MRPL33
1 0.5 0
-1000 0 1000
0.48 1.6
NXT1
0.5 0.25 0
-1000 0 1000
0.081 0.93
SVIP
0.3 0.15 0
-1000 0 1000
0.01 0.39
MAP2
0.2 0.1 0
-1000 0 1000
4e-05 0.25
IGFBP5
0.3 0.15 0
-1000 0 1000
0.00065 0.41
CCDC160
0.3 0.15 0
-1000 0 1000
0.0016 0.39
KLHL4
0.2 0.1 0
-1000 0 1000
2.2e-06 0.32
ENSG00000272741
0.3 0.15 0
-1000 0 1000
0.018 0.5
CBLB
0.3 0.15 0
-1000 0 1000
0.011 0.5
ELF3
0.3 0.15 0
-1000 0 1000
0.0013 0.43
RARA-AS1
0.12 0.06 0
-1000 0 1000
0.00012 0.23
FEZ1
0.16 0.08 0
-1000 0 1000
0.00028 0.27

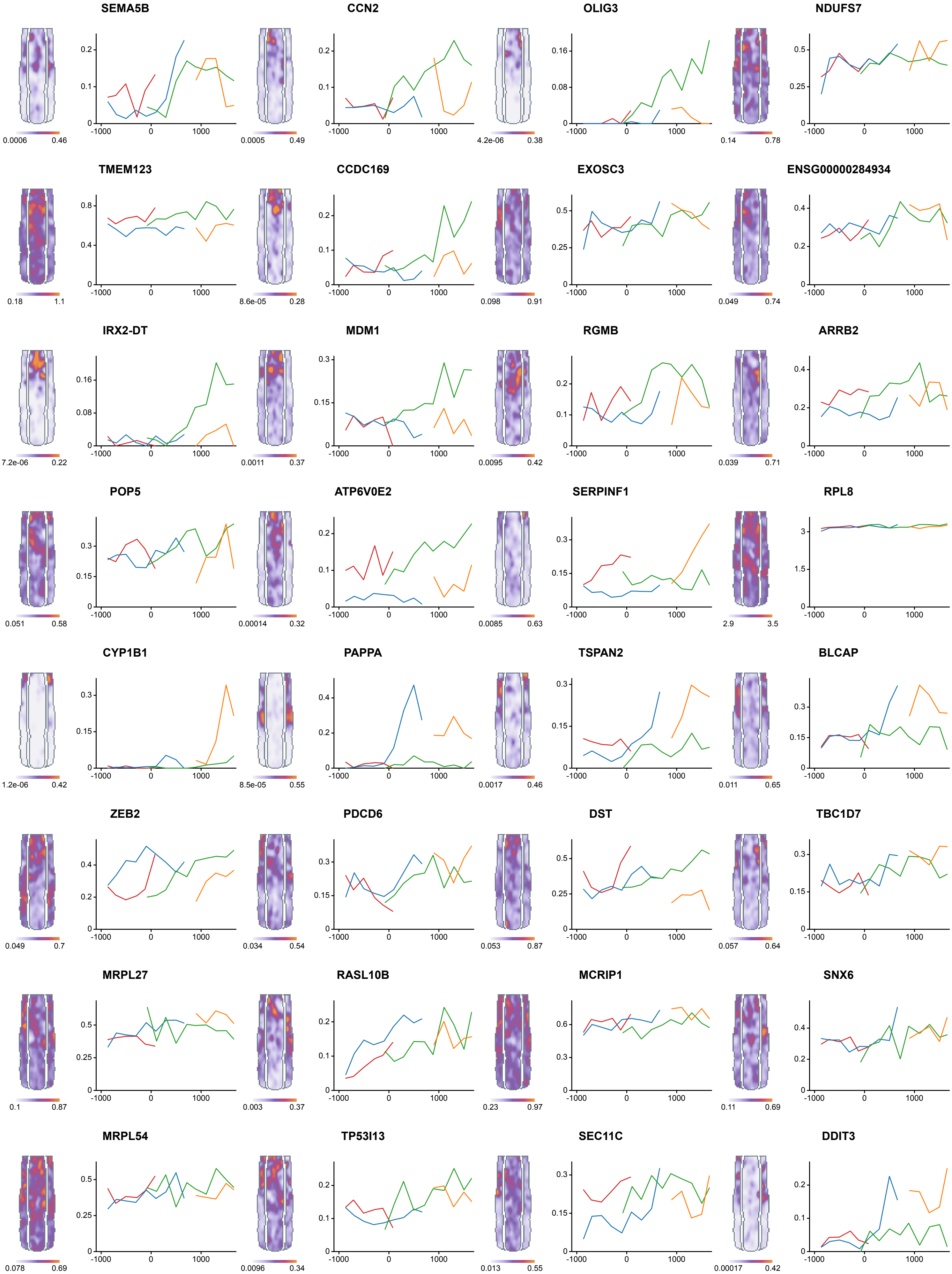

SEMA5B
0.2
0.1
0
-1000 0 1000
0.0006 0.46
CCN2
0.2
0.1
0
-1000 0 1000
0.0005 0.49
OLIG3
0.16
0.08
0
-1000 0 1000
4.2e-06 0.38
NDUFS7
0.5
0.25
0
-1000 0 1000
0.14 0.78
TMEM123
0.8
0.4
0
-1000 0 1000
0.18 1.1
CCDC169
0.2
0.1
0
-1000 0 1000
8.6e-05 0.28
EXOSC3
0.5
0.25
0
-1000 0 1000
0.098 0.91
ENSG00000284934
0.4
0.2
0
-1000 0 1000
0.049 0.74
IRX2-DT
0.16
0.08
0
-1000 0 1000
7.2e-06 0.22
MDM1
0.3
0.15
0
-1000 0 1000
0.0011 0.37
RGMB
0.2
0.1
0
-1000 0 1000
0.0095 0.42
ARRB2
0.4
0.2
0
-1000 0 1000
0.039 0.71
POP5
0.3
0.15
0
-1000 0 1000
0.051 0.58
ATP6V0E2
0.2
0.1
0
-1000 0 1000
0.00014 0.32
SERPINF1
0.3
0.15
0
-1000 0 1000
0.0085 0.63
RPL8
3
1.5
0
-1000 0 1000
2.9 3.5
CYP1B1
0.3
0.15
0
-1000 0 1000
1.2e-06 0.42
PAPPA
0.4
0.2
0
-1000 0 1000
8.5e-05 0.55
TSPAN2
0.3
0.15
0
-1000 0 1000
0.0017 0.46
BLCAP
0.3
0.15
0
-1000 0 1000
0.011 0.65
ZEB2
0.4
0.2
0
-1000 0 1000
0.049 0.7
PDCD6
0.3
0.15
0
-1000 0 1000
0.034 0.54
DST
0.5
0.25
0
-1000 0 1000
0.053 0.87
TBC1D7
0.3
0.15
0
-1000 0 1000
0.057 0.64
MRPL27
0.5
0.25
0
-1000 0 1000
0.1 0.87
RASL10B
0.2
0.1
0
-1000 0 1000
0.003 0.37
MCRIP1
0.6
0.3
0
-1000 0 1000
0.23 0.97
SNX6
0.4
0.2
0
-1000 0 1000
0.11 0.69
MRPL54
0.5
0.25
0
-1000 0 1000
0.078 0.69
TP53I13
0.2
0.1
0
-1000 0 1000
0.0096 0.34
SEC11C
0.3
0.15
0
-1000 0 1000
0.013 0.55
DDIT3
0.2
0.1
0
-1000 0 1000
0.00017 0.42

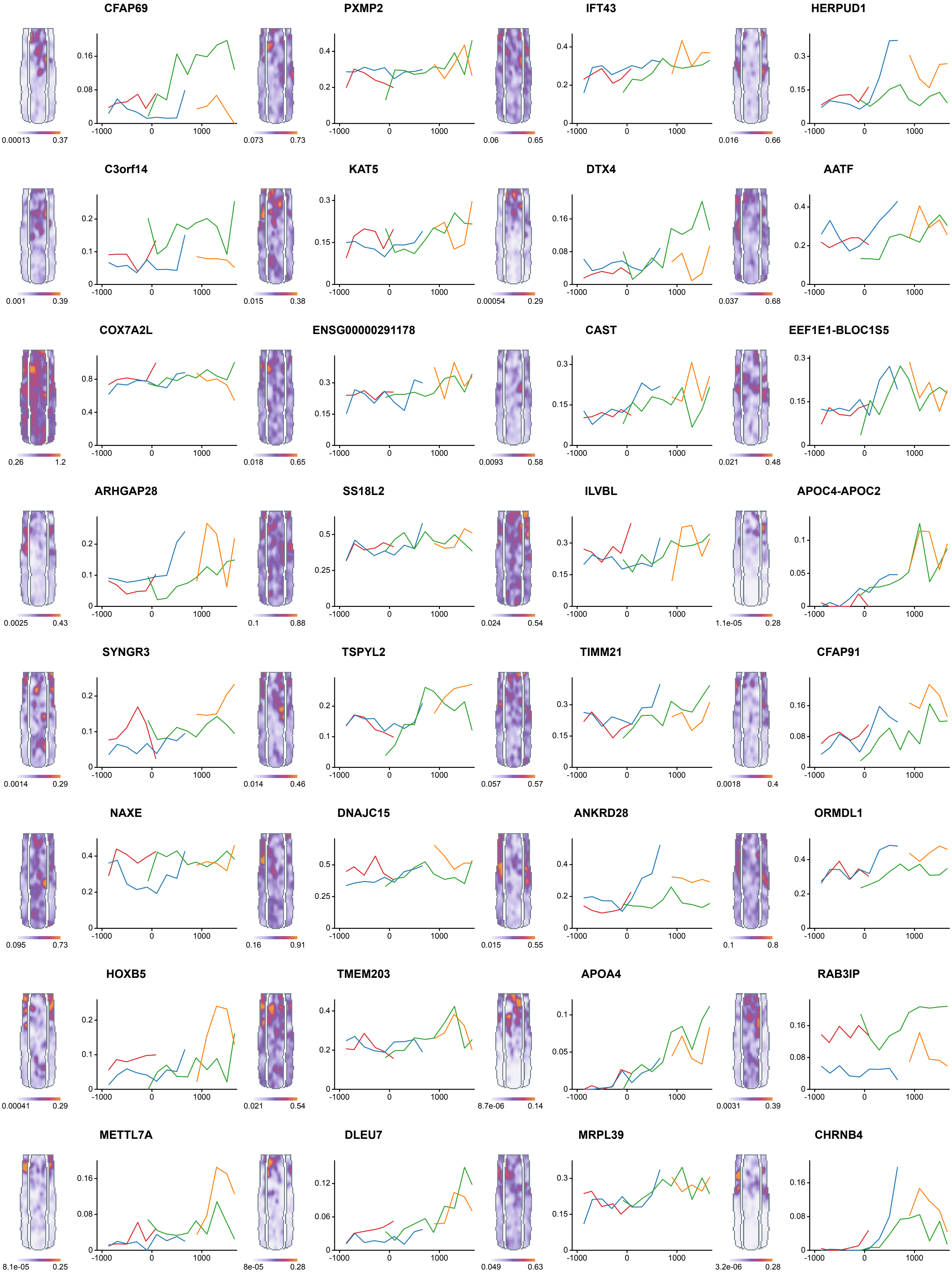

CFAP69
0.16 0.08 0
-1000 0 1000
0.00013 0.37
PXMP2
0.4 0.2 0
-1000 0 1000
0.073 0.73
IFT43
0.4 0.2 0
-1000 0 1000
0.06 0.65
HERPUD1
0.3 0.15 0
-1000 0 1000
0.016 0.66
C3orf14
0.2 0.1 0
-1000 0 1000
0.001 0.39
KAT5
0.3 0.15 0
-1000 0 1000
0.015 0.38
DTX4
0.16 0.08 0
-1000 0 1000
0.00054 0.29
AATF
0.4 0.2 0
-1000 0 1000
0.037 0.68
COX7A2L
0.8 0.4 0
-1000 0 1000
0.26 1.2
ENSG00000291178
0.3 0.15 0
-1000 0 1000
0.018 0.65
CAST
0.3 0.15 0
-1000 0 1000
0.0093 0.58
EEF1E1-BLOC1S5
0.3 0.15 0
-1000 0 1000
0.021 0.48
ARHGAP28
0.2 0.1 0
-1000 0 1000
0.0025 0.43
SS18L2
0.5 0.25 0
-1000 0 1000
0.1 0.88
ILVBL
0.3 0.15 0
-1000 0 1000
0.024 0.54
APOC4-APOC2
0.1 0.05 0
-1000 0 1000
1.1e-05 0.28
SYNGR3
0.2 0.1 0
-1000 0 1000
0.0014 0.29
TSPYL2
0.2 0.1 0
-1000 0 1000
0.014 0.46
TIMM21
0.3 0.15 0
-1000 0 1000
0.057 0.57
CFAP91
0.16 0.08 0
-1000 0 1000
0.0018 0.4
NAXE
0.4 0.2 0
-1000 0 1000
0.095 0.73
DNAJC15
0.5 0.25 0
-1000 0 1000
0.16 0.91
ANKRD28
0.4 0.2 0
-1000 0 1000
0.015 0.55
ORMDL1
0.4 0.2 0
-1000 0 1000
0.1 0.8
HOXB5
0.2 0.1 0
-1000 0 1000
0.00041 0.29
TMEM203
0.4 0.2 0
-1000 0 1000
0.021 0.54
APOA4
0.1 0.05 0
-1000 0 1000
8.7e-06 0.14
RAB3IP
0.16 0.08 0
-1000 0 1000
0.0031 0.39
METTL7A
0.16 0.08 0
-1000 0 1000
8.1e-05 0.25
DLEU7
0.12 0.06 0
-1000 0 1000
8e-05 0.28
MRPL39
0.3 0.15 0
-1000 0 1000
0.049 0.63
CHRNB4
0.16 0.08 0
-1000 0 1000
3.2e-06 0.28

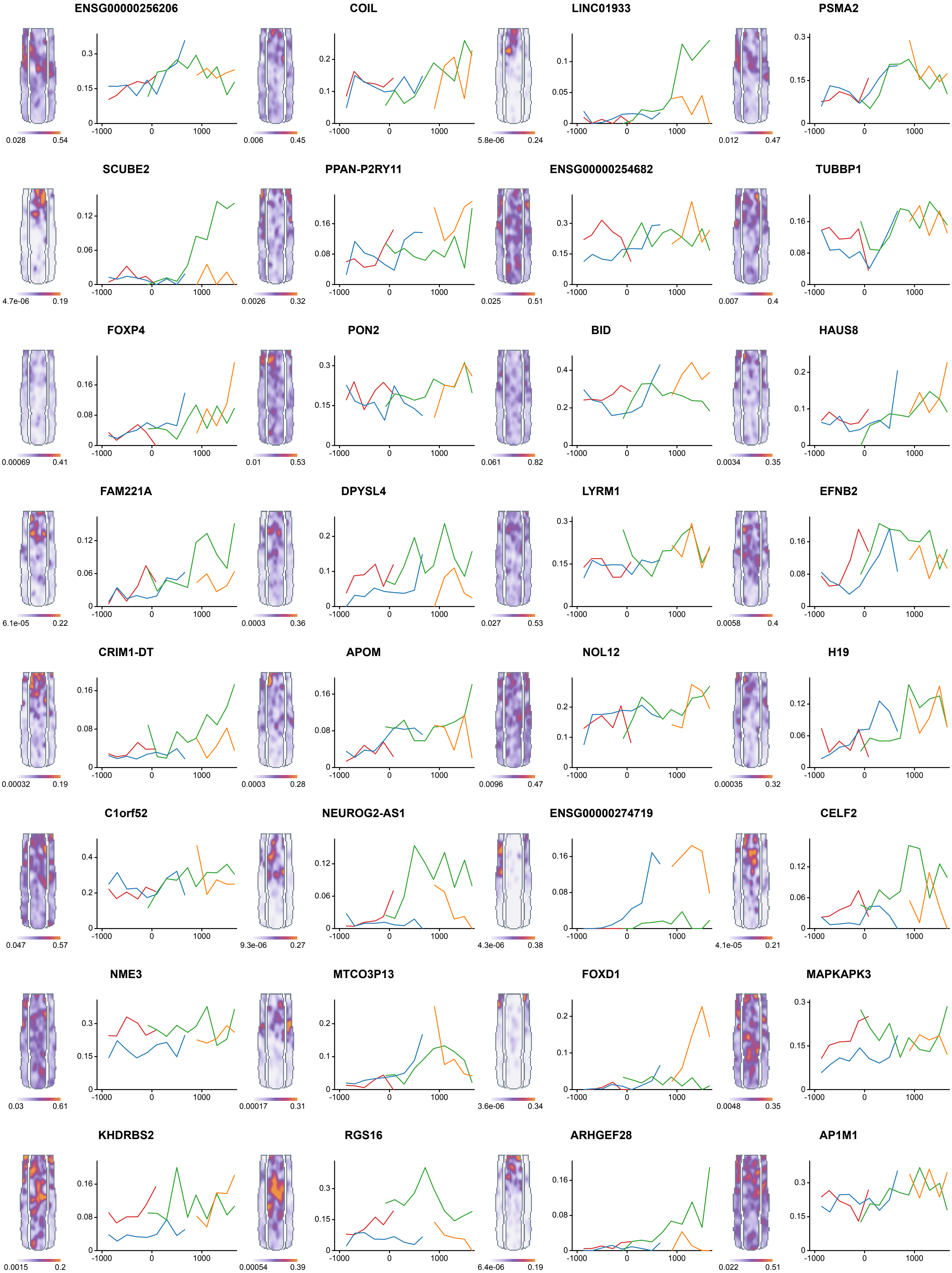

ENSG00000256206
0.3
0.15
0
-1000 0 1000
0.028 0.54
COIL
0.2
0.1
0
-1000 0 1000
0.006 0.45
LINC01933
0.1
0.05
0
-1000 0 1000
5.8e-06 0.24
PSMA2
0.3
0.15
0
-1000 0 1000
0.012 0.47
SCUBE2
0.12
0.06
0
-1000 0 1000
4.7e-06 0.19
PPAN-P2RY11
0.16
0.08
0
-1000 0 1000
0.0026 0.32
ENSG00000254682
0.3
0.15
0
-1000 0 1000
0.025 0.51
TUBBP1
0.16
0.08
0
-1000 0 1000
0.007 0.4
FOXP4
0.16
0.08
0
-1000 0 1000
0.00069 0.41
PON2
0.3
0.15
0
-1000 0 1000
0.01 0.53
BID
0.4
0.2
0
-1000 0 1000
0.061 0.82
HAUS8
0.2
0.1
0
-1000 0 1000
0.0034 0.35
FAM221A
0.12
0.06
0
-1000 0 1000
6.1e-05 0.22
DPYSL4
0.2
0.1
0
-1000 0 1000
0.0003 0.36
LYRM1
0.3
0.15
0
-1000 0 1000
0.027 0.53
EFNB2
0.16
0.08
0
-1000 0 1000
0.0058 0.4
CRIM1-DT
0.16
0.08
0
-1000 0 1000
0.00032 0.19
APOM
0.16
0.08
0
-1000 0 1000
0.0003 0.28
NOL12
0.2
0.1
0
-1000 0 1000
0.0096 0.47
H19
0.12
0.06
0
-1000 0 1000
0.00035 0.32
C1orf52
0.4
0.2
0
-1000 0 1000
0.047 0.57
NEUROG2-AS1
0.12
0.06
0
-1000 0 1000
9.3e-06 0.27
ENSG00000274719
0.16
0.08
0
-1000 0 1000
4.3e-06 0.38
CELF2
0.12
0.06
0
-1000 0 1000
4.1e-05 0.21
NME3
0.3
0.15
0
-1000 0 1000
0.03 0.61
MTCO3P13
0.2
0.1
0
-1000 0 1000
0.00017 0.31
FOXD1
0.2
0.1
0
-1000 0 1000
3.6e-06 0.34
MAPKAPK3
0.3
0.15
0
-1000 0 1000
0.0048 0.35
KHDRBS2
0.16
0.08
0
-1000 0 1000
0.0015 0.2
RGS16
0.3
0.15
0
-1000 0 1000
0.00054 0.39
ARHGEF28
0.16
0.08
0
-1000 0 1000
6.4e-06 0.19
AP1M1
0.3
0.15
0
-1000 0 1000
0.022 0.51

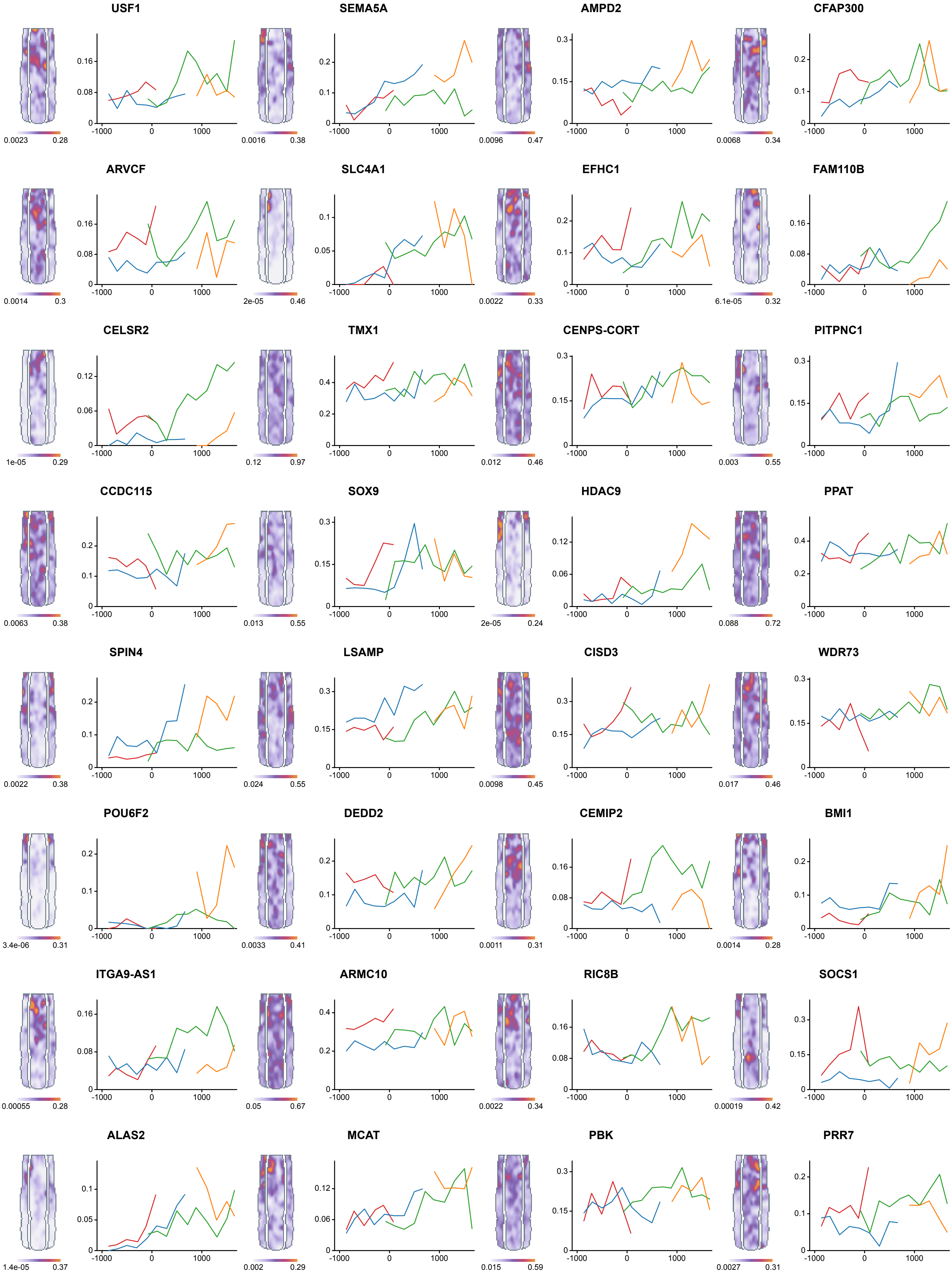

USF1
0.0023 0.28
0 0.08 0.16
-1000 0 1000
SEMA5A
0.0016 0.38
0 0.1 0.2
-1000 0 1000
AMPD2
0.0096 0.47
0 0.15 0.3
-1000 0 1000
CFAP300
0.0068 0.34
0 0.1 0.2
-1000 0 1000
ARVCF
0.0014 0.3
0 0.08 0.16
-1000 0 1000
SLC4A1
2e-05 0.46
0 0.05 0.1
-1000 0 1000
EFHC1
0.0022 0.33
0 0.1 0.2
-1000 0 1000
FAM110B
6.1e-05 0.32
0 0.08 0.16
-1000 0 1000
CELSR2
1e-05 0.29
0 0.06 0.12
-1000 0 1000
TMX1
0.12 0.97
0 0.2 0.4
-1000 0 1000
CENPS-CORT
0.012 0.46
0 0.15 0.3
-1000 0 1000
PITPNC1
0.003 0.55
0 0.15 0.3
-1000 0 1000
CCDC115
0.0063 0.38
0 0.1 0.2
-1000 0 1000
SOX9
0.013 0.55
0 0.15 0.3
-1000 0 1000
HDAC9
2e-05 0.24
0 0.06 0.12
-1000 0 1000
PPAT
0.088 0.72
0 0.2 0.4
-1000 0 1000
SPIN4
0.0022 0.38
0 0.1 0.2
-1000 0 1000
LSAMP
0.024 0.55
0 0.15 0.3
-1000 0 1000
CISD3
0.0098 0.45
0 0.15 0.3
-1000 0 1000
WDR73
0.017 0.46
0 0.15 0.3
-1000 0 1000
POU6F2
3.4e-06 0.31
0 0.1 0.2
-1000 0 1000
DEDD2
0.0033 0.41
0 0.1 0.2
-1000 0 1000
CEMIP2
0.0011 0.31
0 0.08 0.16
-1000 0 1000
BMI1
0.0014 0.28
0 0.1 0.2
-1000 0 1000
ITGA9-AS1
0.00055 0.28
0 0.08 0.16
-1000 0 1000
ARMC10
0.05 0.67
0 0.2 0.4
-1000 0 1000
RIC8B
0.0022 0.34
0 0.08 0.16
-1000 0 1000
SOCS1
0.00019 0.42
0 0.15 0.3
-1000 0 1000
ALAS2
1.4e-05 0.37
0 0.05 0.1
-1000 0 1000
MCAT
0.002 0.29
0 0.06 0.12
-1000 0 1000
PBK
0.015 0.59
0 0.15 0.3
-1000 0 1000
PRR7
0.0027 0.31
0 0.1 0.2
-1000 0 1000

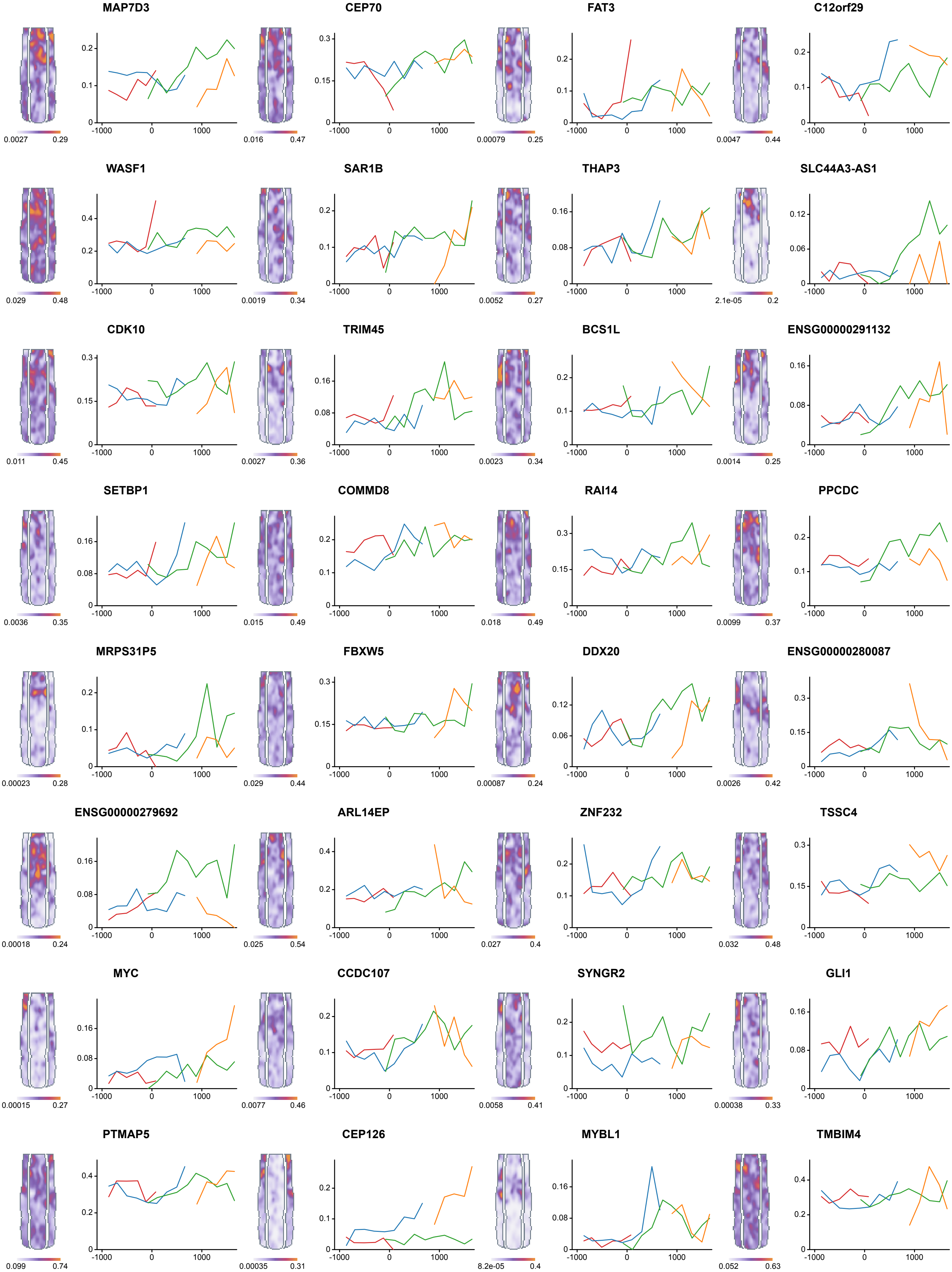

MAP7D3
0.2 0.1 0
-1000 0 1000
0.0027 0.29
CEP70
0.3 0.15 0
-1000 0 1000
0.016 0.47
FAT3
0.2 0.1 0
-1000 0 1000
0.00079 0.25
C12orf29
0.2 0.1 0
-1000 0 1000
0.0047 0.44
WASF1
0.4 0.2 0
-1000 0 1000
0.029 0.48
SAR1B
0.2 0.1 0
-1000 0 1000
0.0019 0.34
THAP3
0.16 0.08 0
-1000 0 1000
0.0052 0.27
SLC44A3-AS1
0.12 0.06 0
-1000 0 1000
2.1e-05 0.2
CDK10
0.3 0.15 0
-1000 0 1000
0.011 0.45
TRIM45
0.16 0.08 0
-1000 0 1000
0.0027 0.36
BCS1L
0.2 0.1 0
-1000 0 1000
0.0023 0.34
ENSG00000291132
0.16 0.08 0
-1000 0 1000
0.0014 0.25
SETBP1
0.16 0.08 0
-1000 0 1000
0.0036 0.35
COMMD8
0.2 0.1 0
-1000 0 1000
0.015 0.49
RAI14
0.3 0.15 0
-1000 0 1000
0.018 0.49
PPCDC
0.2 0.1 0
-1000 0 1000
0.0099 0.37
MRPS31P5
0.2 0.1 0
-1000 0 1000
0.00023 0.28
FBXW5
0.3 0.15 0
-1000 0 1000
0.029 0.44
DDX20
0.12 0.06 0
-1000 0 1000
0.00087 0.24
ENSG00000280087
0.3 0.15 0
-1000 0 1000
0.0026 0.42
ENSG00000279692
0.16 0.08 0
-1000 0 1000
0.00018 0.24
ARL14EP
0.4 0.2 0
-1000 0 1000
0.025 0.54
ZNF232
0.2 0.1 0
-1000 0 1000
0.027 0.4
TSSC4
0.3 0.15 0
-1000 0 1000
0.032 0.48
MYC
0.16 0.08 0
-1000 0 1000
0.00015 0.27
CCDC107
0.2 0.1 0
-1000 0 1000
0.0077 0.46
SYNGR2
0.2 0.1 0
-1000 0 1000
0.0058 0.41
GLI1
0.16 0.08 0
-1000 0 1000
0.00038 0.33
PTMAP5
0.4 0.2 0
-1000 0 1000
0.099 0.74
CEP126
0.2 0.1 0
-1000 0 1000
0.00035 0.31
MYBL1
0.16 0.08 0
-1000 0 1000
8.2e-05 0.4
TMBIM4
0.4 0.2 0
-1000 0 1000
0.052 0.63

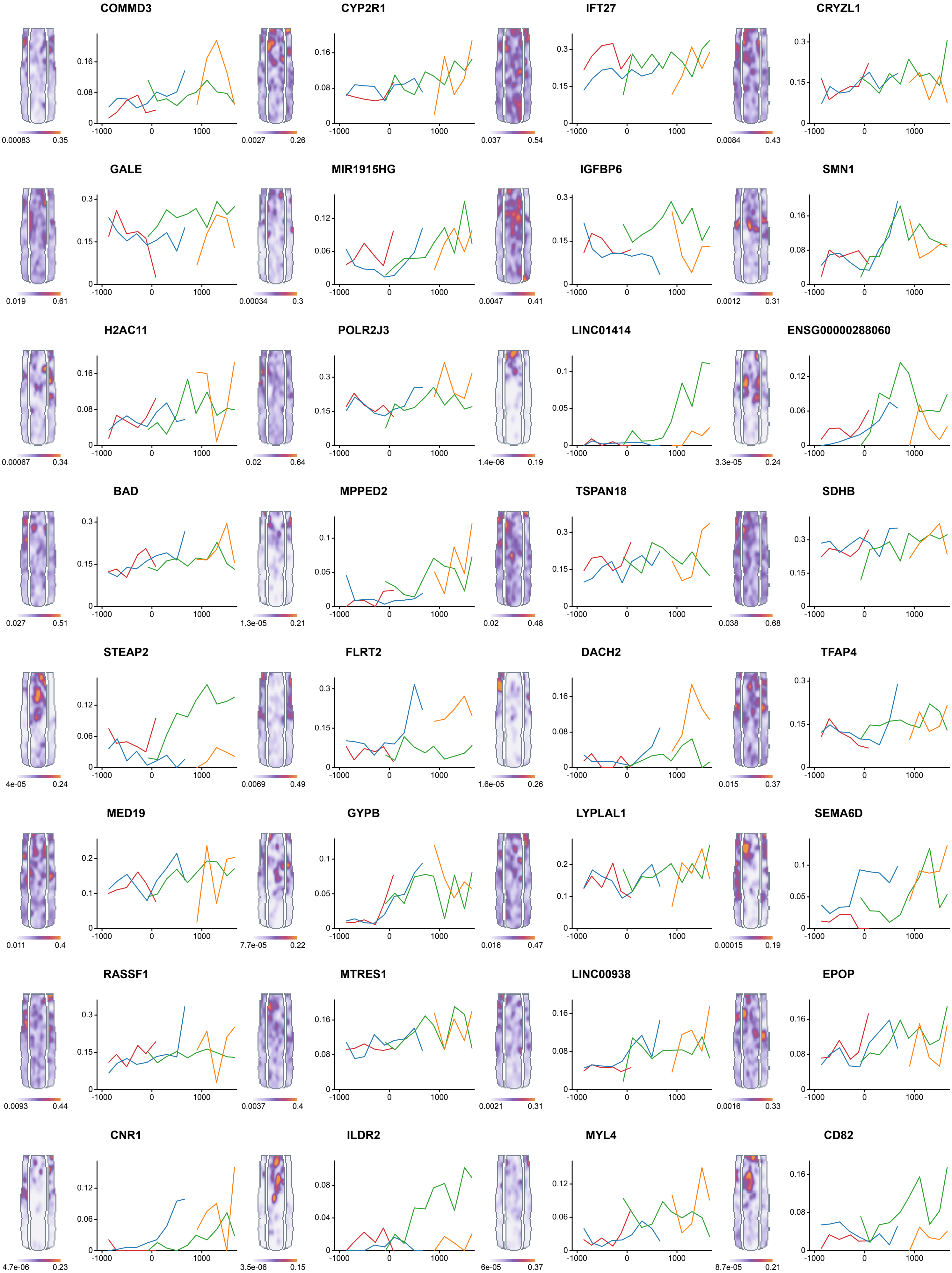

COMMD3
0.16 0.08 0
-1000 0 1000
0.00083 0.35
CYP2R1
0.16 0.08 0
-1000 0 1000
0.0027 0.26
IFT27
0.3 0.15 0
-1000 0 1000
0.037 0.54
CRYZL1
0.3 0.15 0
-1000 0 1000
0.0084 0.43
GALE
0.3 0.15 0
-1000 0 1000
0.019 0.61
MIR1915HG
0.12 0.06 0
-1000 0 1000
0.00034 0.3
IGFBP6
0.3 0.15 0
-1000 0 1000
0.0047 0.41
SMN1
0.16 0.08 0
-1000 0 1000
0.0012 0.31
H2AC11
0.16 0.08 0
-1000 0 1000
0.00067 0.34
POLR2J3
0.3 0.15 0
-1000 0 1000
0.02 0.64
LINC01414
0.1 0.05 0
-1000 0 1000
1.4e-06 0.19
ENSG00000288060
0.12 0.06 0
-1000 0 1000
3.3e-05 0.24
BAD
0.3 0.15 0
-1000 0 1000
0.027 0.51
MPPED2
0.1 0.05 0
-1000 0 1000
1.3e-05 0.21
TSPAN18
0.3 0.15 0
-1000 0 1000
0.02 0.48
SDHB
0.3 0.15 0
-1000 0 1000
0.038 0.68
STEAP2
0.12 0.06 0
-1000 0 1000
4e-05 0.24
FLRT2
0.3 0.15 0
-1000 0 1000
0.0069 0.49
DACH2
0.16 0.08 0
-1000 0 1000
1.6e-05 0.26
TFAP4
0.3 0.15 0
-1000 0 1000
0.015 0.37
MED19
0.2 0.1 0
-1000 0 1000
0.011 0.4
GYPB
0.1 0.05 0
-1000 0 1000
7.7e-05 0.22
LYPLAL1
0.2 0.1 0
-1000 0 1000
0.016 0.47
SEMA6D
0.1 0.05 0
-1000 0 1000
0.00015 0.19
RASSF1
0.3 0.15 0
-1000 0 1000
0.0093 0.44
MTRES1
0.16 0.08 0
-1000 0 1000
0.0037 0.4
LINC00938
0.16 0.08 0
-1000 0 1000
0.0021 0.31
EPOP
0.16 0.08 0
-1000 0 1000
0.0016 0.33
CNR1
0.12 0.06 0
-1000 0 1000
4.7e-06 0.23
ILDR2
0.08 0.04 0
-1000 0 1000
3.5e-06 0.15
MYL4
0.12 0.06 0
-1000 0 1000
6e-05 0.37
CD82
0.16 0.08 0
-1000 0 1000
8.7e-05 0.21

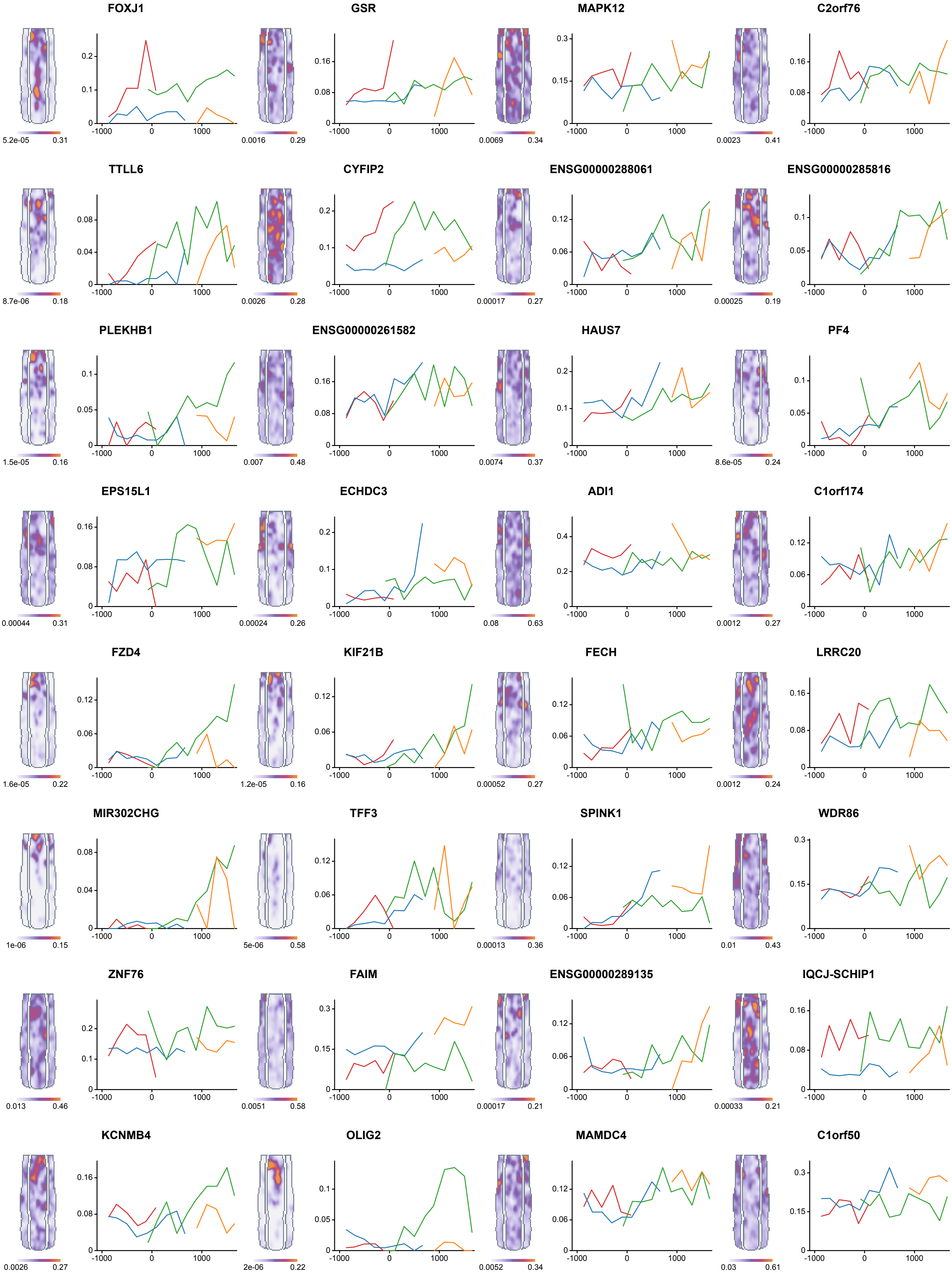

FOXJ1
0, 0.1, 0.2
-1000, 0, 1000
5.2e-05, 0.31
GSR
0, 0.08, 0.16
-1000, 0, 1000
0.0016, 0.29
MAPK12
0, 0.15, 0.3
-1000, 0, 1000
0.0069, 0.34
C2orf76
0, 0.08, 0.16
-1000, 0, 1000
0.0023, 0.41
TTLL6
0, 0.04, 0.08
-1000, 0, 1000
8.7e-06, 0.18
CYFIP2
0, 0.1, 0.2
-1000, 0, 1000
0.0026, 0.28
ENSG00000288061
0, 0.06, 0.12
-1000, 0, 1000
0.00017, 0.27
ENSG00000285816
0, 0.05, 0.1
-1000, 0, 1000
0.00025, 0.19
PLEKHB1
0, 0.05, 0.1
-1000, 0, 1000
1.5e-05, 0.16
ENSG00000261582
0, 0.08, 0.16
-1000, 0, 1000
0.007, 0.48
HAUS7
0, 0.1, 0.2
-1000, 0, 1000
0.0074, 0.37
PF4
0, 0.05, 0.1
-1000, 0, 1000
8.6e-05, 0.24
EPS15L1
0, 0.08, 0.16
-1000, 0, 1000
0.00044, 0.31
ECHDC3
0, 0.1, 0.2
-1000, 0, 1000
0.00024, 0.26
ADI1
0, 0.2, 0.4
-1000, 0, 1000
0.08, 0.63
C1orf174
0, 0.06, 0.12
-1000, 0, 1000
0.0012, 0.27
FZD4
0, 0.06, 0.12
-1000, 0, 1000
1.6e-05, 0.22
KIF21B
0, 0.06, 0.12
-1000, 0, 1000
1.2e-05, 0.16
FECH
0, 0.06, 0.12
-1000, 0, 1000
0.00052, 0.27
LRRC20
0, 0.08, 0.16
-1000, 0, 1000
0.0012, 0.24
MIR302CHG
0, 0.04, 0.08
-1000, 0, 1000
1e-06, 0.15
TFF3
0, 0.06, 0.12
-1000, 0, 1000
5e-06, 0.58
SPINK1
0, 0.06, 0.12
-1000, 0, 1000
0.00013, 0.36
WDR86
0, 0.15, 0.3
-1000, 0, 1000
0.01, 0.43
ZNF76
0, 0.1, 0.2
-1000, 0, 1000
0.013, 0.46
FAIM
0, 0.15, 0.3
-1000, 0, 1000
0.0051, 0.58
ENSG00000289135
0, 0.06, 0.12
-1000, 0, 1000
0.00017, 0.21
IQCJ-SCHIP1
0, 0.08, 0.16
-1000, 0, 1000
0.00033, 0.21
KCNMB4
0, 0.08, 0.16
-1000, 0, 1000
0.0026, 0.27
OLIG2
0, 0.05, 0.1
-1000, 0, 1000
2e-06, 0.22
MAMDC4
0, 0.06, 0.12
-1000, 0, 1000
0.0052, 0.34
C1orf50
0, 0.15, 0.3
-1000, 0, 1000
0.03, 0.61

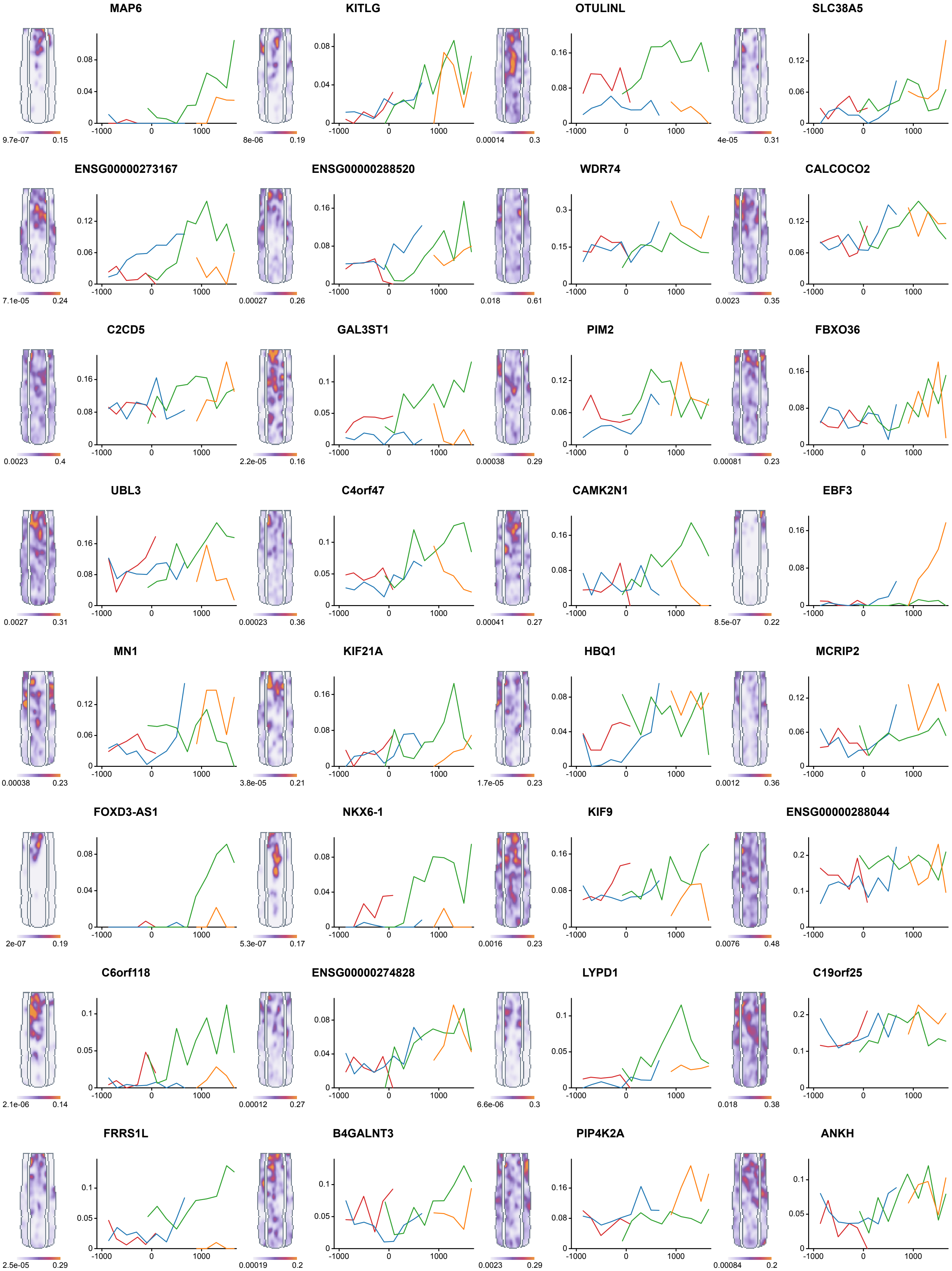

MAP6
0.08 0.04 0
-1000 0 1000
9.7e-07 0.15
KITLG
0.08 0.04 0
-1000 0 1000
8e-06 0.19
OTULINL
0.16 0.08 0
-1000 0 1000
0.00014 0.3
SLC38A5
0.12 0.06 0
-1000 0 1000
4e-05 0.31
ENSG00000273167
0.12 0.06 0
-1000 0 1000
7.1e-05 0.24
ENSG00000288520
0.16 0.08 0
-1000 0 1000
0.00027 0.26
WDR74
0.3 0.15 0
-1000 0 1000
0.018 0.61
CALCOCO2
0.12 0.06 0
-1000 0 1000
0.0023 0.35
C2CD5
0.16 0.08 0
-1000 0 1000
0.0023 0.4
GAL3ST1
0.1 0.05 0
-1000 0 1000
2.2e-05 0.16
PIM2
0.12 0.06 0
-1000 0 1000
0.00038 0.29
FBXO36
0.16 0.08 0
-1000 0 1000
0.00081 0.23
UBL3
0.16 0.08 0
-1000 0 1000
0.0027 0.31
C4orf47
0.1 0.05 0
-1000 0 1000
0.00023 0.36
CAMK2N1
0.16 0.08 0
-1000 0 1000
0.00041 0.27
EBF3
0.16 0.08 0
-1000 0 1000
8.5e-07 0.22
MN1
0.12 0.06 0
-1000 0 1000
0.00038 0.23
KIF21A
0.16 0.08 0
-1000 0 1000
3.8e-05 0.21
HBQ1
0.08 0.04 0
-1000 0 1000
1.7e-05 0.23
MCRIP2
0.12 0.06 0
-1000 0 1000
0.0012 0.36
FOXD3-AS1
0.08 0.04 0
-1000 0 1000
2e-07 0.19
NKX6-1
0.08 0.04 0
-1000 0 1000
5.3e-07 0.17
KIF9
0.16 0.08 0
-1000 0 1000
0.0016 0.23
ENSG00000288044
0.2 0.1 0
-1000 0 1000
0.0076 0.48
C6orf118
0.1 0.05 0
-1000 0 1000
2.1e-06 0.14
ENSG00000274828
0.08 0.04 0
-1000 0 1000
0.00012 0.27
LYPD1
0.1 0.05 0
-1000 0 1000
6.6e-06 0.3
C19orf25
0.2 0.1 0
-1000 0 1000
0.018 0.38
FRRS1L
0.1 0.05 0
-1000 0 1000
2.5e-05 0.29
B4GALNT3
0.1 0.05 0
-1000 0 1000
0.00019 0.2
PIP4K2A
0.16 0.08 0
-1000 0 1000
0.0023 0.29
ANKH
0.1 0.05 0
-1000 0 1000
0.00084 0.2

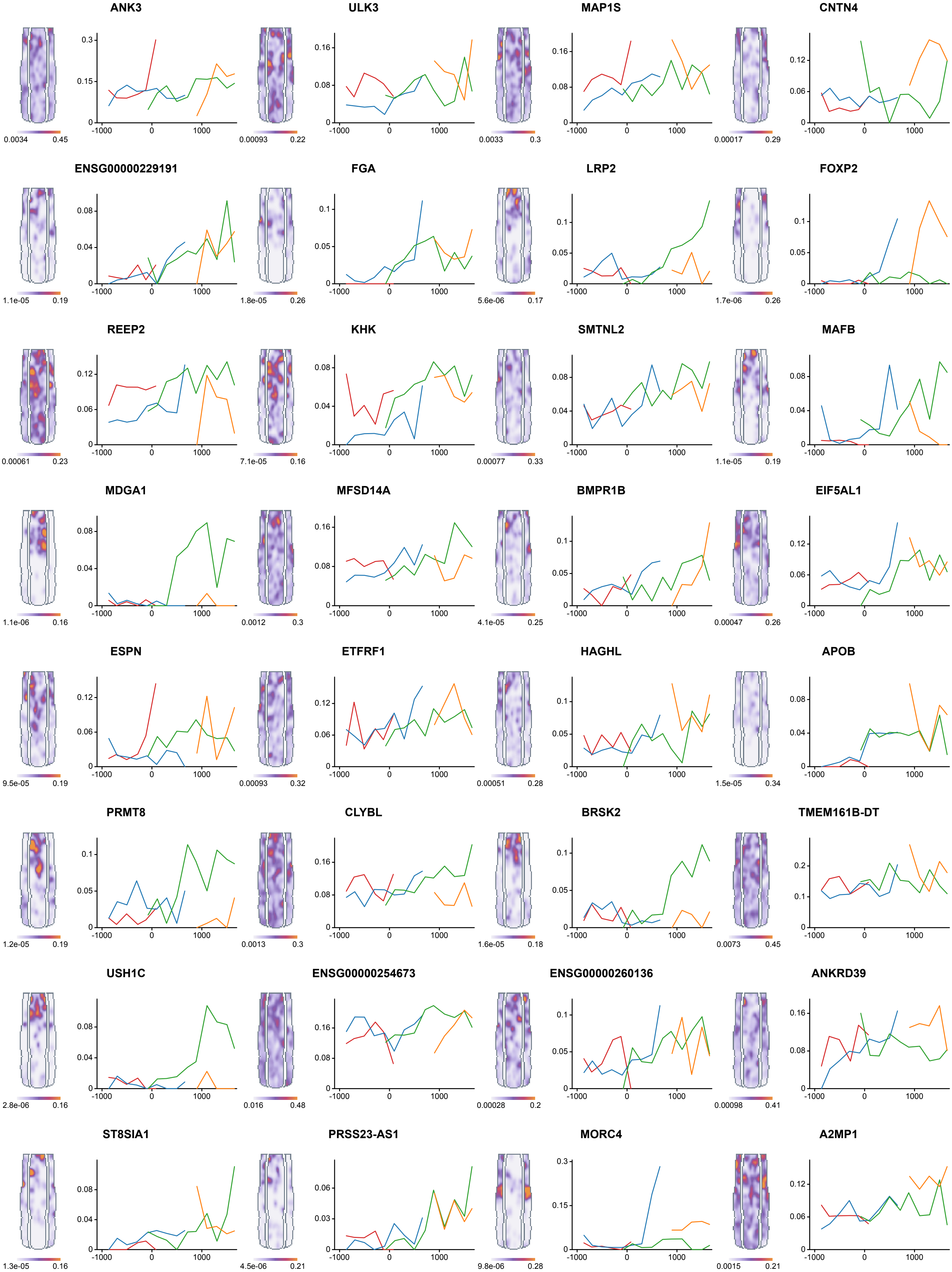

ANK3
0.3 0.15 0
-1000 0 1000
0.0034 0.45
ULK3
0.16 0.08 0
-1000 0 1000
0.00093 0.22
MAP1S
0.16 0.08 0
-1000 0 1000
0.0033 0.3
CNTN4
0.12 0.06 0
-1000 0 1000
0.00017 0.29
ENSG00000229191
0.08 0.04 0
-1000 0 1000
1.1e-05 0.19
FGA
0.1 0.05 0
-1000 0 1000
1.8e-05 0.26
LRP2
0.1 0.05 0
-1000 0 1000
5.6e-06 0.17
FOXP2
0.1 0.05 0
-1000 0 1000
1.7e-06 0.26
REEP2
0.12 0.06 0
-1000 0 1000
0.00061 0.23
KHK
0.08 0.04 0
-1000 0 1000
7.1e-05 0.16
SMTNL2
0.08 0.04 0
-1000 0 1000
0.00077 0.33
MAFB
0.08 0.04 0
-1000 0 1000
1.1e-05 0.19
MDGA1
0.08 0.04 0
-1000 0 1000
1.1e-06 0.16
MFSD14A
0.16 0.08 0
-1000 0 1000
0.0012 0.3
BMPR1B
0.1 0.05 0
-1000 0 1000
4.1e-05 0.25
EIF5AL1
0.12 0.06 0
-1000 0 1000
0.00047 0.26
ESPN
0.12 0.06 0
-1000 0 1000
9.5e-05 0.19
ETFRF1
0.12 0.06 0
-1000 0 1000
0.00093 0.32
HAGHL
0.1 0.05 0
-1000 0 1000
0.00051 0.28
APOB
0.08 0.04 0
-1000 0 1000
1.5e-05 0.34
PRMT8
0.1 0.05 0
-1000 0 1000
1.2e-05 0.19
CLYBL
0.16 0.08 0
-1000 0 1000
0.0013 0.3
BRSK2
0.1 0.05 0
-1000 0 1000
1.6e-05 0.18
TMEM161B-DT
0.2 0.1 0
-1000 0 1000
0.0073 0.45
USH1C
0.08 0.04 0
-1000 0 1000
2.8e-06 0.16
ENSG00000254673
0.16 0.08 0
-1000 0 1000
0.016 0.48
ENSG00000260136
0.1 0.05 0
-1000 0 1000
0.00028 0.2
ANKRD39
0.16 0.08 0
-1000 0 1000
0.00098 0.41
ST8SIA1
0.08 0.04 0
-1000 0 1000
1.3e-05 0.16
PRSS23-AS1
0.06 0.03 0
-1000 0 1000
4.5e-06 0.21
MORC4
0.3 0.15 0
-1000 0 1000
9.8e-06 0.28
A2MP1
0.12 0.06 0
-1000 0 1000
0.0015 0.21

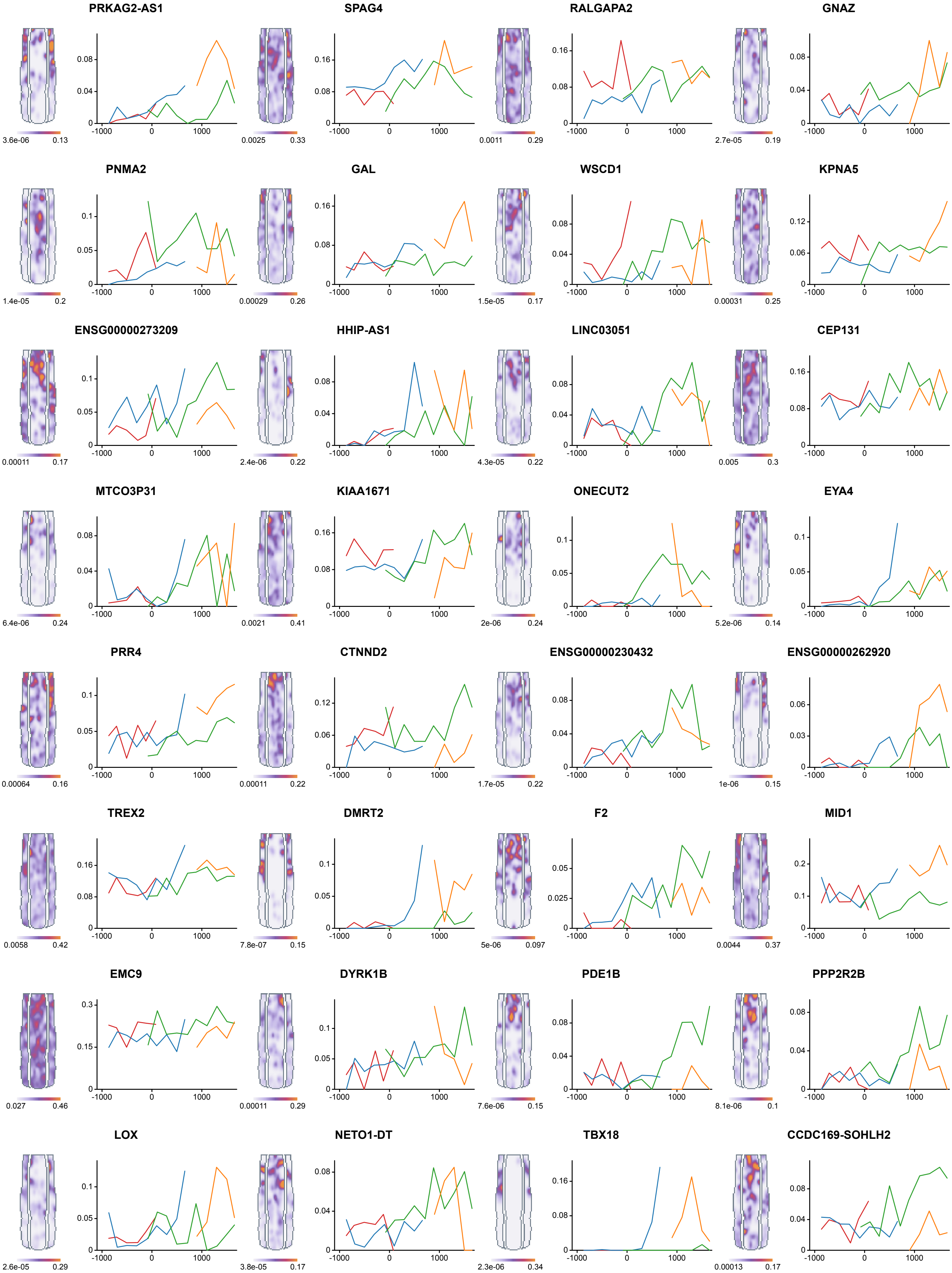

PRKAG2-AS1
0.08
0.04
0
-1000 0 1000
3.6e-06 0.13
SPAG4
0.16
0.08
0
-1000 0 1000
0.0025 0.33
RALGAPA2
0.16
0.08
0
-1000 0 1000
0.0011 0.29
GNAZ
0.08
0.04
0
-1000 0 1000
2.7e-05 0.19
PNMA2
0.1
0.05
0
-1000 0 1000
1.4e-05 0.2
GAL
0.16
0.08
0
-1000 0 1000
0.00029 0.26
WSCD1
0.08
0.04
0
-1000 0 1000
1.5e-05 0.17
KPNA5
0.12
0.06
0
-1000 0 1000
0.00031 0.25
ENSG00000273209
0.1
0.05
0
-1000 0 1000
0.00011 0.17
HHIP-AS1
0.08
0.04
0
-1000 0 1000
2.4e-06 0.22
LINC03051
0.08
0.04
0
-1000 0 1000
4.3e-05 0.22
CEP131
0.16
0.08
0
-1000 0 1000
0.005 0.3
MTCO3P31
0.08
0.04
0
-1000 0 1000
6.4e-06 0.24
KIAA1671
0.16
0.08
0
-1000 0 1000
0.0021 0.41
ONECUT2
0.1
0.05
0
-1000 0 1000
2e-06 0.24
EYA4
0.1
0.05
0
-1000 0 1000
5.2e-06 0.14
PRR4
0.1
0.05
0
-1000 0 1000
0.00064 0.16
CTNND2
0.12
0.06
0
-1000 0 1000
0.00011 0.22
ENSG00000230432
0.08
0.04
0
-1000 0 1000
1.7e-05 0.22
ENSG00000262920
0.06
0.03
0
-1000 0 1000
1e-06 0.15
TREX2
0.16
0.08
0
-1000 0 1000
0.0058 0.42
DMRT2
0.1
0.05
0
-1000 0 1000
7.8e-07 0.15
F2
0.05
0.025
0
-1000 0 1000
5e-06 0.097
MID1
0.2
0.1
0
-1000 0 1000
0.0044 0.37
EMC9
0.3
0.15
0
-1000 0 1000
0.027 0.46
DYRK1B
0.1
0.05
0
-1000 0 1000
0.00011 0.29
PDE1B
0.08
0.04
0
-1000 0 1000
7.6e-06 0.15
PPP2R2B
0.08
0.04
0
-1000 0 1000
8.1e-06 0.1
LOX
0.1
0.05
0
-1000 0 1000
2.6e-05 0.29
NETO1-DT
0.08
0.04
0
-1000 0 1000
3.8e-05 0.17
TBX18
0.16
0.08
0
-1000 0 1000
2.3e-06 0.34
CCDC169-SOHLH2
0.08
0.04
0
-1000 0 1000
0.00013 0.17

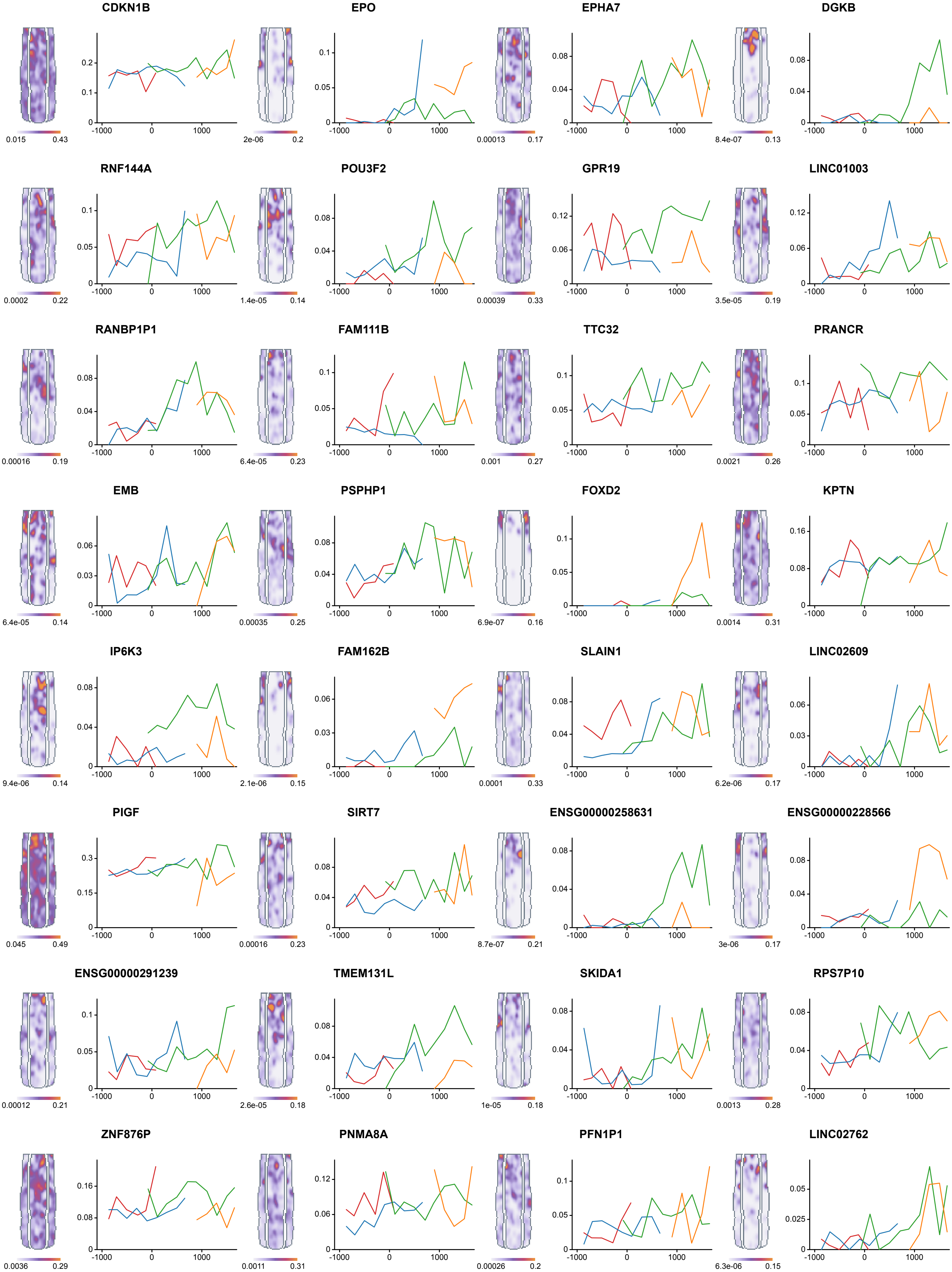

CDKN1B
0.2
0.1
0
-1000 0 1000
0.015 0.43
EPO
0.1
0.05
0
-1000 0 1000
2e-06 0.2
EPHA7
0.08
0.04
0
-1000 0 1000
0.00013 0.17
DGKB
0.08
0.04
0
-1000 0 1000
8.4e-07 0.13
RNF144A
0.1
0.05
0
-1000 0 1000
0.0002 0.22
POU3F2
0.08
0.04
0
-1000 0 1000
1.4e-05 0.14
GPR19
0.12
0.06
0
-1000 0 1000
0.00039 0.33
LINC01003
0.12
0.06
0
-1000 0 1000
3.5e-05 0.19
RANBP1P1
0.08
0.04
0
-1000 0 1000
0.00016 0.19
FAM111B
0.1
0.05
0
-1000 0 1000
6.4e-05 0.23
TTC32
0.1
0.05
0
-1000 0 1000
0.001 0.27
PRANCR
0.1
0.05
0
-1000 0 1000
0.0021 0.26
EMB
0.06
0.03
0
-1000 0 1000
6.4e-05 0.14
PSPHP1
0.08
0.04
0
-1000 0 1000
0.00035 0.25
FOXD2
0.1
0.05
0
-1000 0 1000
6.9e-07 0.16
KPTN
0.16
0.08
0
-1000 0 1000
0.0014 0.31
IP6K3
0.08
0.04
0
-1000 0 1000
9.4e-06 0.14
FAM162B
0.06
0.03
0
-1000 0 1000
2.1e-06 0.15
SLAIN1
0.08
0.04
0
-1000 0 1000
0.0001 0.33
LINC02609
0.06
0.03
0
-1000 0 1000
6.2e-06 0.17
PIGF
0.3
0.15
0
-1000 0 1000
0.045 0.49
SIRT7
0.08
0.04
0
-1000 0 1000
0.00016 0.23
ENSG00000258631
0.08
0.04
0
-1000 0 1000
8.7e-07 0.21
ENSG00000228566
0.08
0.04
0
-1000 0 1000
3e-06 0.17
ENSG00000291239
0.1
0.05
0
-1000 0 1000
0.00012 0.21
TMEM131L
0.08
0.04
0
-1000 0 1000
2.6e-05 0.18
SKIDA1
0.08
0.04
0
-1000 0 1000
1e-05 0.18
RPS7P10
0.08
0.04
0
-1000 0 1000
0.0013 0.28
ZNF876P
0.16
0.08
0
-1000 0 1000
0.0036 0.29
PNMA8A
0.12
0.06
0
-1000 0 1000
0.0011 0.31
PFN1P1
0.1
0.05
0
-1000 0 1000
0.00026 0.2
LINC02762
0.05
0.025
0
-1000 0 1000
6.3e-06 0.15

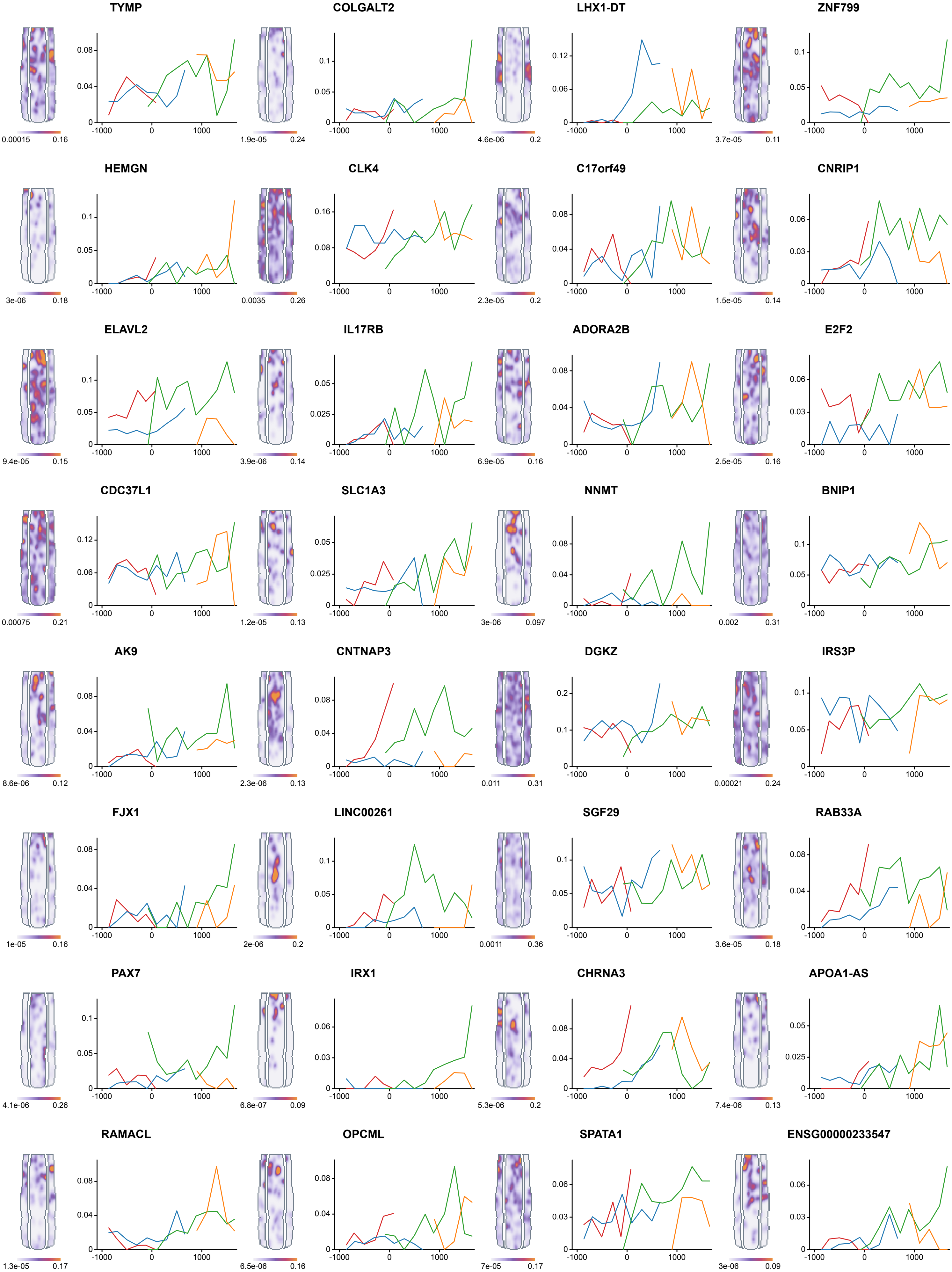

TYMP
0.08 0.04 0
-1000 0 1000
0.00015 0.16
COLGALT2
0.1 0.05 0
-1000 0 1000
1.9e-05 0.24
LHX1-DT
0.12 0.06 0
-1000 0 1000
4.6e-06 0.2
ZNF799
0.1 0.05 0
-1000 0 1000
3.7e-05 0.11
HEMGN
0.1 0.05 0
-1000 0 1000
3e-06 0.18
CLK4
0.16 0.08 0
-1000 0 1000
0.0035 0.26
C17orf49
0.08 0.04 0
-1000 0 1000
2.3e-05 0.2
CNRIP1
0.06 0.03 0
-1000 0 1000
1.5e-05 0.14
ELAVL2
0.1 0.05 0
-1000 0 1000
9.4e-05 0.15
IL17RB
0.05 0.025 0
-1000 0 1000
3.9e-06 0.14
ADORA2B
0.08 0.04 0
-1000 0 1000
6.9e-05 0.16
E2F2
0.06 0.03 0
-1000 0 1000
2.5e-05 0.16
CDC37L1
0.12 0.06 0
-1000 0 1000
0.00075 0.21
SLC1A3
0.05 0.025 0
-1000 0 1000
1.2e-05 0.13
NNMT
0.08 0.04 0
-1000 0 1000
3e-06 0.097
BNIP1
0.1 0.05 0
-1000 0 1000
0.002 0.31
AK9
0.08 0.04 0
-1000 0 1000
8.6e-06 0.12
CNTNAP3
0.08 0.04 0
-1000 0 1000
2.3e-06 0.13
DGKZ
0.2 0.1 0
-1000 0 1000
0.011 0.31
IRS3P
0.1 0.05 0
-1000 0 1000
0.00021 0.24
FJX1
0.08 0.04 0
-1000 0 1000
1e-05 0.16
LINC00261
0.1 0.05 0
-1000 0 1000
2e-06 0.2
SGF29
0.1 0.05 0
-1000 0 1000
0.0011 0.36
RAB33A
0.08 0.04 0
-1000 0 1000
3.6e-05 0.18
PAX7
0.1 0.05 0
-1000 0 1000
4.1e-06 0.26
IRX1
0.06 0.03 0
-1000 0 1000
6.8e-07 0.09
CHRNA3
0.08 0.04 0
-1000 0 1000
5.3e-06 0.2
APOA1-AS
0.05 0.025 0
-1000 0 1000
7.4e-06 0.13
RAMACL
0.08 0.04 0
-1000 0 1000
1.3e-05 0.17
OPCML
0.08 0.04 0
-1000 0 1000
6.5e-06 0.16
SPATA1
0.06 0.03 0
-1000 0 1000
7e-05 0.17
ENSG00000233547
0.06 0.03 0
-1000 0 1000
3e-06 0.09

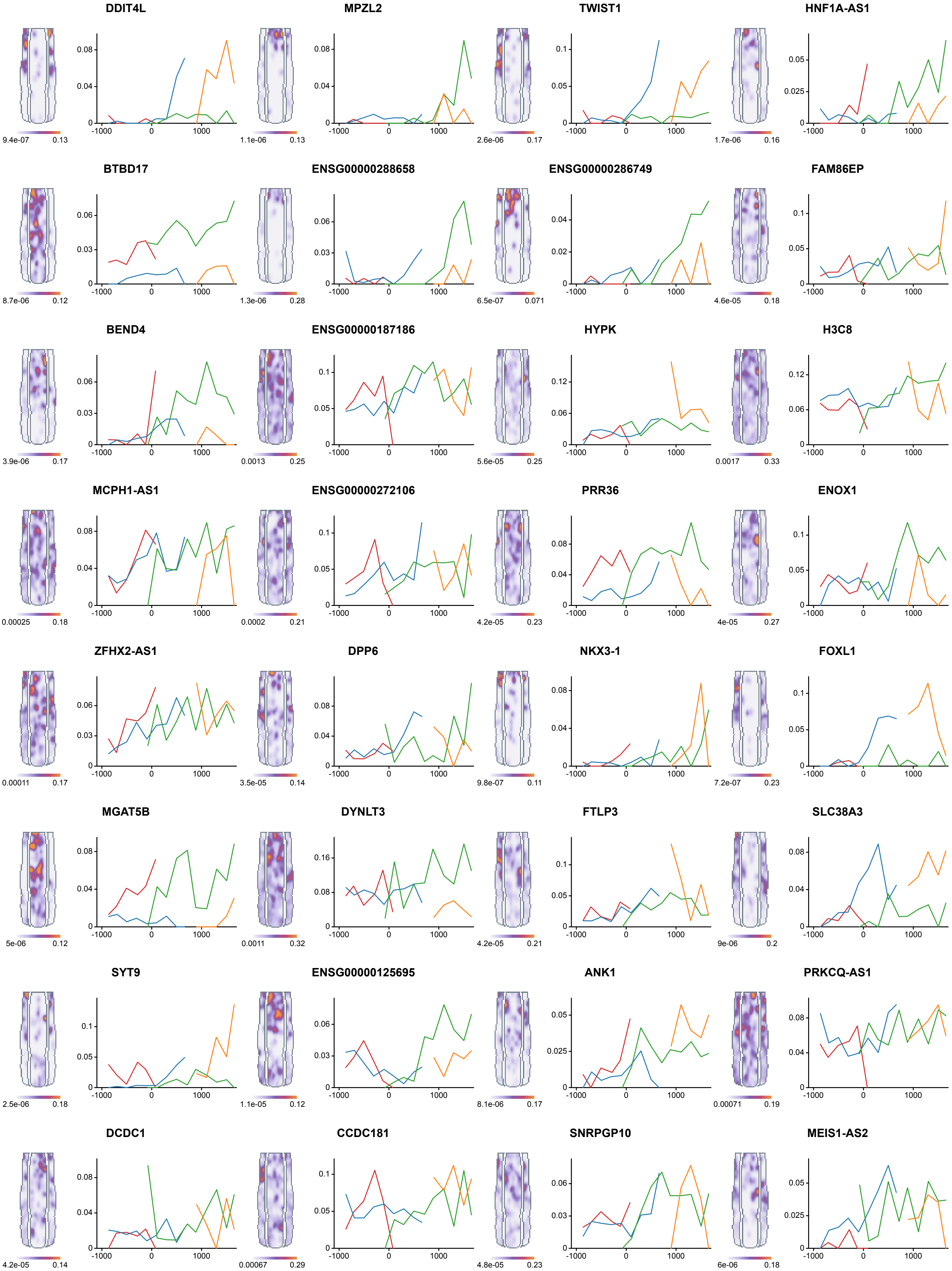

DDIT4L
0.08 0.04 0
-1000 0 1000
9.4e-07 0.13
MPZL2
0.08 0.04 0
-1000 0 1000
1.1e-06 0.13
TWIST1
0.1 0.05 0
-1000 0 1000
2.6e-06 0.17
HNF1A-AS1
0.05 0.025 0
-1000 0 1000
1.7e-06 0.16
BTBD17
0.06 0.03 0
-1000 0 1000
8.7e-06 0.12
ENSG00000288658
0.06 0.03 0
-1000 0 1000
1.3e-06 0.28
ENSG00000286749
0.04 0.02 0
-1000 0 1000
6.5e-07 0.071
FAM86EP
0.1 0.05 0
-1000 0 1000
4.6e-05 0.18
BEND4
0.06 0.03 0
-1000 0 1000
3.9e-06 0.17
ENSG00000187186
0.1 0.05 0
-1000 0 1000
0.0013 0.25
HYPK
0.12 0.06 0
-1000 0 1000
5.6e-05 0.25
H3C8
0.12 0.06 0
-1000 0 1000
0.0017 0.33
MCPH1-AS1
0.08 0.04 0
-1000 0 1000
0.00025 0.18
ENSG00000272106
0.1 0.05 0
-1000 0 1000
0.0002 0.21
PRR36
0.08 0.04 0
-1000 0 1000
4.2e-05 0.23
ENOX1
0.1 0.05 0
-1000 0 1000
4e-05 0.27
ZFHX2-AS1
0.06 0.03 0
-1000 0 1000
0.00011 0.17
DPP6
0.08 0.04 0
-1000 0 1000
3.5e-05 0.14
NKX3-1
0.08 0.04 0
-1000 0 1000
9.8e-07 0.11
FOXL1
0.1 0.05 0
-1000 0 1000
7.2e-07 0.23
MGAT5B
0.08 0.04 0
-1000 0 1000
5e-06 0.12
DYNLT3
0.16 0.08 0
-1000 0 1000
0.0011 0.32
FTLP3
0.1 0.05 0
-1000 0 1000
4.2e-05 0.21
SLC38A3
0.08 0.04 0
-1000 0 1000
9e-06 0.2
SYT9
0.1 0.05 0
-1000 0 1000
2.5e-06 0.18
ENSG00000125695
0.06 0.03 0
-1000 0 1000
1.1e-05 0.12
ANK1
0.05 0.025 0
-1000 0 1000
8.1e-06 0.17
PRKCQ-AS1
0.08 0.04 0
-1000 0 1000
0.00071 0.19
DCDC1
0.08 0.04 0
-1000 0 1000
4.2e-05 0.14
CCDC181
0.1 0.05 0
-1000 0 1000
0.00067 0.29
SNRPGP10
0.06 0.03 0
-1000 0 1000
4.8e-05 0.23
MEIS1-AS2
0.05 0.025 0
-1000 0 1000
6e-06 0.18

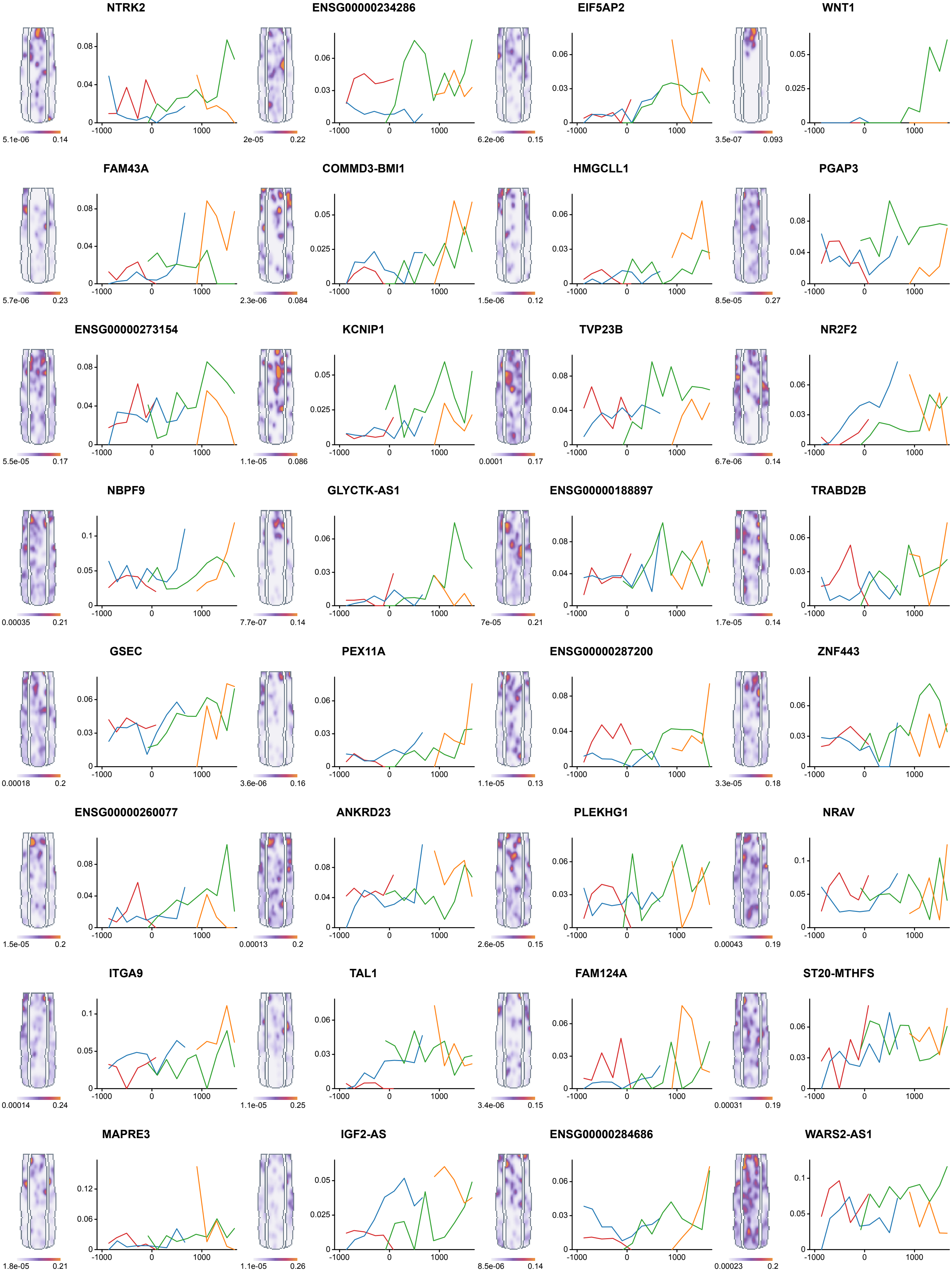

NTRK2
0.08
0.04
0
-1000 0 1000
5.1e-06 0.14

ENSG00000234286
0.06
0.03
0
-1000 0 1000
2e-05 0.22

EIF5AP2
0.06
0.03
0
-1000 0 1000
6.2e-06 0.15

WNT1
0.05
0.025
0
-1000 0 1000
3.5e-07 0.093

FAM43A
0.08
0.04
0
-1000 0 1000
5.7e-06 0.23

COMMD3-BMI1
0.05
0.025
0
-1000 0 1000
2.3e-06 0.084

HMGCLL1
0.06
0.03
0
-1000 0 1000
1.5e-06 0.12

PGAP3
0.08
0.04
0
-1000 0 1000
8.5e-05 0.27

ENSG00000273154
0.08
0.04
0
-1000 0 1000
5.5e-05 0.17

KCNIP1
0.05
0.025
0
-1000 0 1000
1.1e-05 0.086

TVP23B
0.08
0.04
0
-1000 0 1000
0.0001 0.17

NR2F2
0.06
0.03
0
-1000 0 1000
6.7e-06 0.14

NBPF9
0.1
0.05
0
-1000 0 1000
0.00035 0.21

GLYCTK-AS1
0.06
0.03
0
-1000 0 1000
7.7e-07 0.14

ENSG00000188897
0.08
0.04
0
-1000 0 1000
7e-05 0.21

TRABD2B
0.06
0.03
0
-1000 0 1000
1.7e-05 0.14

GSEC
0.06
0.03
0
-1000 0 1000
0.00018 0.2

PEX11A
0.06
0.03
0
-1000 0 1000
3.6e-06 0.16

ENSG00000287200
0.08
0.04
0
-1000 0 1000
1.1e-05 0.13

ZNF443
0.06
0.03
0
-1000 0 1000
3.3e-05 0.18

ENSG00000260077
0.08
0.04
0
-1000 0 1000
1.5e-05 0.2

ANKRD23
0.08
0.04
0
-1000 0 1000
0.00013 0.2

PLEKHG1
0.06
0.03
0
-1000 0 1000
2.6e-05 0.15

NRAV
0.1
0.05
0
-1000 0 1000
0.00043 0.19

ITGA9
0.1
0.05
0
-1000 0 1000
0.00014 0.24

TAL1
0.06
0.03
0
-1000 0 1000
1.1e-05 0.25

FAM124A
0.06
0.03
0
-1000 0 1000
3.4e-06 0.15

ST20-MTHFS
0.06
0.03
0
-1000 0 1000
0.00031 0.19

MAPRE3
0.12
0.06
0
-1000 0 1000
1.8e-05 0.21

IGF2-AS
0.05
0.025
0
-1000 0 1000
1.1e-05 0.26

ENSG00000284686
0.06
0.03
0
-1000 0 1000
8.5e-06 0.14

WARS2-AS1
0.1
0.05
0
-1000 0 1000
0.00023 0.2

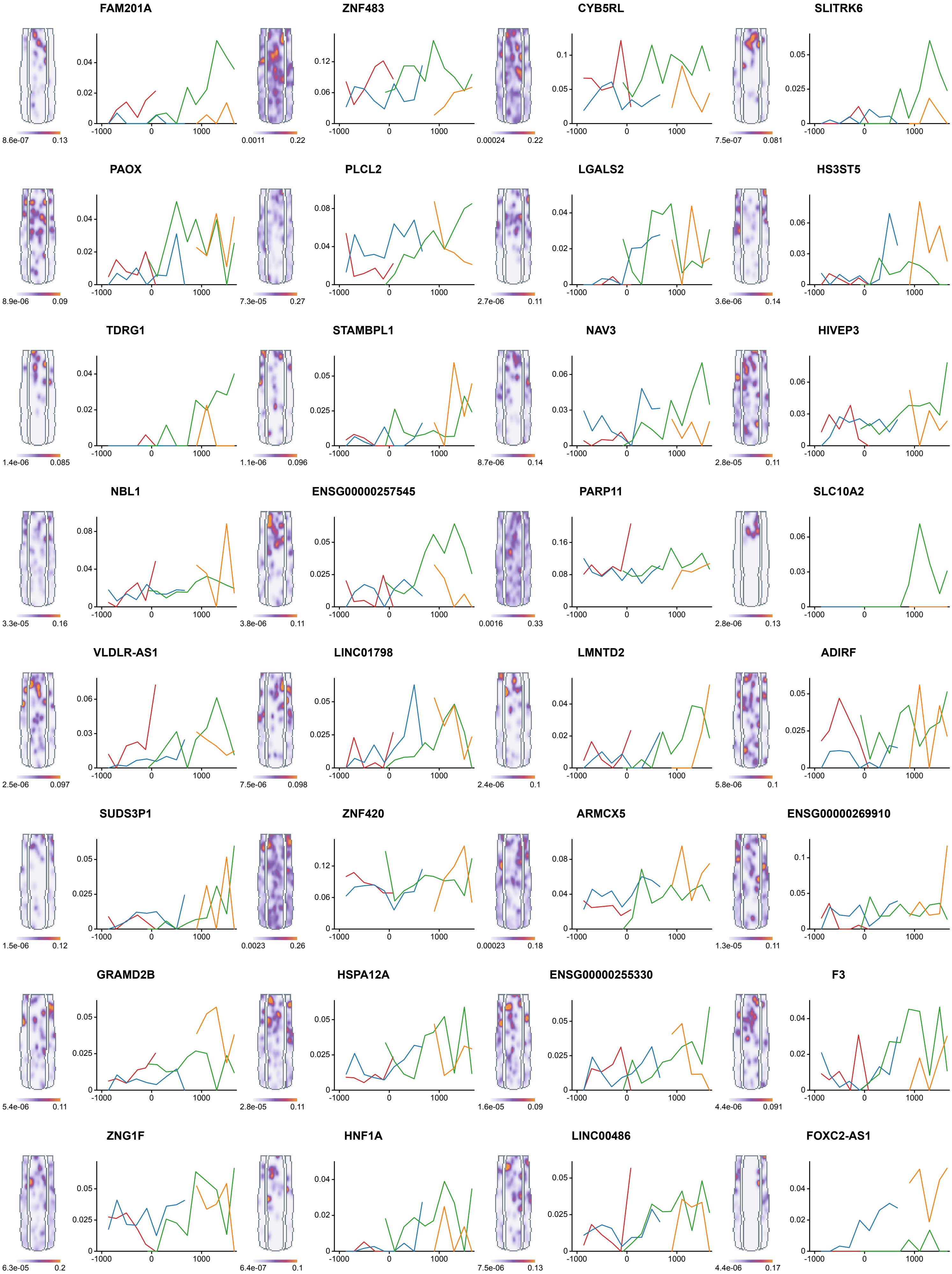

FAM201A
0.04 0.02 0
-1000 0 1000
8.6e-07 0.13
ZNF483
0.12 0.06 0
-1000 0 1000
0.0011 0.22
CYB5RL
0.1 0.05 0
-1000 0 1000
0.00024 0.22
SLITRK6
0.05 0.025 0
-1000 0 1000
7.5e-07 0.081
PAOX
0.04 0.02 0
-1000 0 1000
8.9e-06 0.09
PLCL2
0.08 0.04 0
-1000 0 1000
7.3e-05 0.27
LGALS2
0.04 0.02 0
-1000 0 1000
2.7e-06 0.11
HS3ST5
0.06 0.03 0
-1000 0 1000
3.6e-06 0.14
TDRG1
0.04 0.02 0
-1000 0 1000
1.4e-06 0.085
STAMBPL1
0.05 0.025 0
-1000 0 1000
1.1e-06 0.096
NAV3
0.06 0.03 0
-1000 0 1000
8.7e-06 0.14
HIVEP3
0.06 0.03 0
-1000 0 1000
2.8e-05 0.11
NBL1
0.08 0.04 0
-1000 0 1000
3.3e-05 0.16
ENSG00000257545
0.05 0.025 0
-1000 0 1000
3.8e-06 0.11
PARP11
0.16 0.08 0
-1000 0 1000
0.0016 0.33
SLC10A2
0.06 0.03 0
-1000 0 1000
2.8e-06 0.13
VLDLR-AS1
0.06 0.03 0
-1000 0 1000
2.5e-06 0.097
LINC01798
0.05 0.025 0
-1000 0 1000
7.5e-06 0.098
LMNTD2
0.04 0.02 0
-1000 0 1000
2.4e-06 0.1
ADIRF
0.05 0.025 0
-1000 0 1000
5.8e-06 0.1
SUDS3P1
0.05 0.025 0
-1000 0 1000
1.5e-06 0.12
ZNF420
0.12 0.06 0
-1000 0 1000
0.0023 0.26
ARMCX5
0.08 0.04 0
-1000 0 1000
0.00023 0.18
ENSG00000269910
0.1 0.05 0
-1000 0 1000
1.3e-05 0.11
GRAMD2B
0.05 0.025 0
-1000 0 1000
5.4e-06 0.11
HSPA12A
0.05 0.025 0
-1000 0 1000
2.8e-05 0.11
ENSG00000255330
0.05 0.025 0
-1000 0 1000
1.6e-05 0.09
F3
0.04 0.02 0
-1000 0 1000
4.4e-06 0.091
ZNG1F
0.05 0.025 0
-1000 0 1000
6.3e-05 0.2
HNF1A
0.04 0.02 0
-1000 0 1000
6.4e-07 0.1
LINC00486
0.05 0.025 0
-1000 0 1000
7.5e-06 0.13
FOXC2-AS1
0.04 0.02 0
-1000 0 1000
4.4e-06 0.17

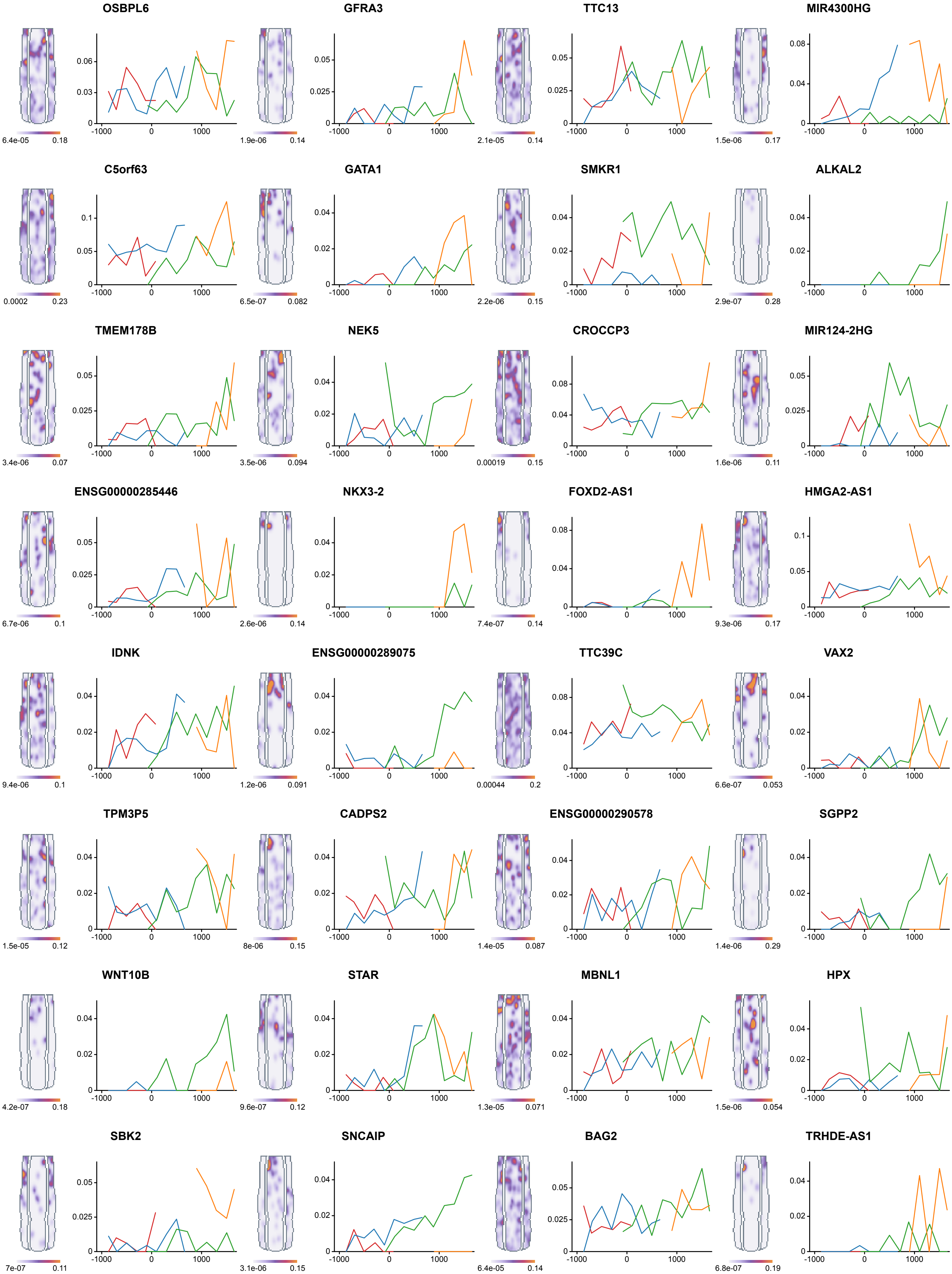

OSBPL6
0.06
0.03
0
-1000 0 1000
6.4e-05 0.18
GFRA3
0.05
0.025
0
-1000 0 1000
1.9e-06 0.14
TTC13
0.05
0.025
0
-1000 0 1000
2.1e-05 0.14
MIR4300HG
0.08
0.04
0
-1000 0 1000
1.5e-06 0.17
C5orf63
0.1
0.05
0
-1000 0 1000
0.0002 0.23
GATA1
0.04
0.02
0
-1000 0 1000
6.5e-07 0.082
SMKR1
0.04
0.02
0
-1000 0 1000
2.2e-06 0.15
ALKAL2
0.04
0.02
0
-1000 0 1000
2.9e-07 0.28
TMEM178B
0.05
0.025
0
-1000 0 1000
3.4e-06 0.07
NEK5
0.04
0.02
0
-1000 0 1000
3.5e-06 0.094
CROCCP3
0.08
0.04
0
-1000 0 1000
0.00019 0.15
MIR124-2HG
0.05
0.025
0
-1000 0 1000
1.6e-06 0.11
ENSG00000285446
0.05
0.025
0
-1000 0 1000
6.7e-06 0.1
NKX3-2
0.04
0.02
0
-1000 0 1000
2.6e-06 0.14
FOXD2-AS1
0.08
0.04
0
-1000 0 1000
7.4e-07 0.14
HMGA2-AS1
0.1
0.05
0
-1000 0 1000
9.3e-06 0.17
IDNK
0.04
0.02
0
-1000 0 1000
9.4e-06 0.1
ENSG00000289075
0.04
0.02
0
-1000 0 1000
1.2e-06 0.091
TTC39C
0.08
0.04
0
-1000 0 1000
0.00044 0.2
VAX2
0.04
0.02
0
-1000 0 1000
6.6e-07 0.053
TPM3P5
0.04
0.02
0
-1000 0 1000
1.5e-05 0.12
CADPS2
0.04
0.02
0
-1000 0 1000
8e-06 0.15
ENSG00000290578
0.04
0.02
0
-1000 0 1000
1.4e-05 0.087
SGPP2
0.04
0.02
0
-1000 0 1000
1.4e-06 0.29
WNT10B
0.04
0.02
0
-1000 0 1000
4.2e-07 0.18
STAR
0.04
0.02
0
-1000 0 1000
9.6e-07 0.12
MBNL1
0.04
0.02
0
-1000 0 1000
1.3e-05 0.071
HPX
0.04
0.02
0
-1000 0 1000
1.5e-06 0.054
SBK2
0.05
0.025
0
-1000 0 1000
7e-07 0.11
SNCAIP
0.04
0.02
0
-1000 0 1000
3.1e-06 0.15
BAG2
0.05
0.025
0
-1000 0 1000
6.4e-05 0.14
TRHDE-AS1
0.04
0.02
0
-1000 0 1000
6.8e-07 0.19

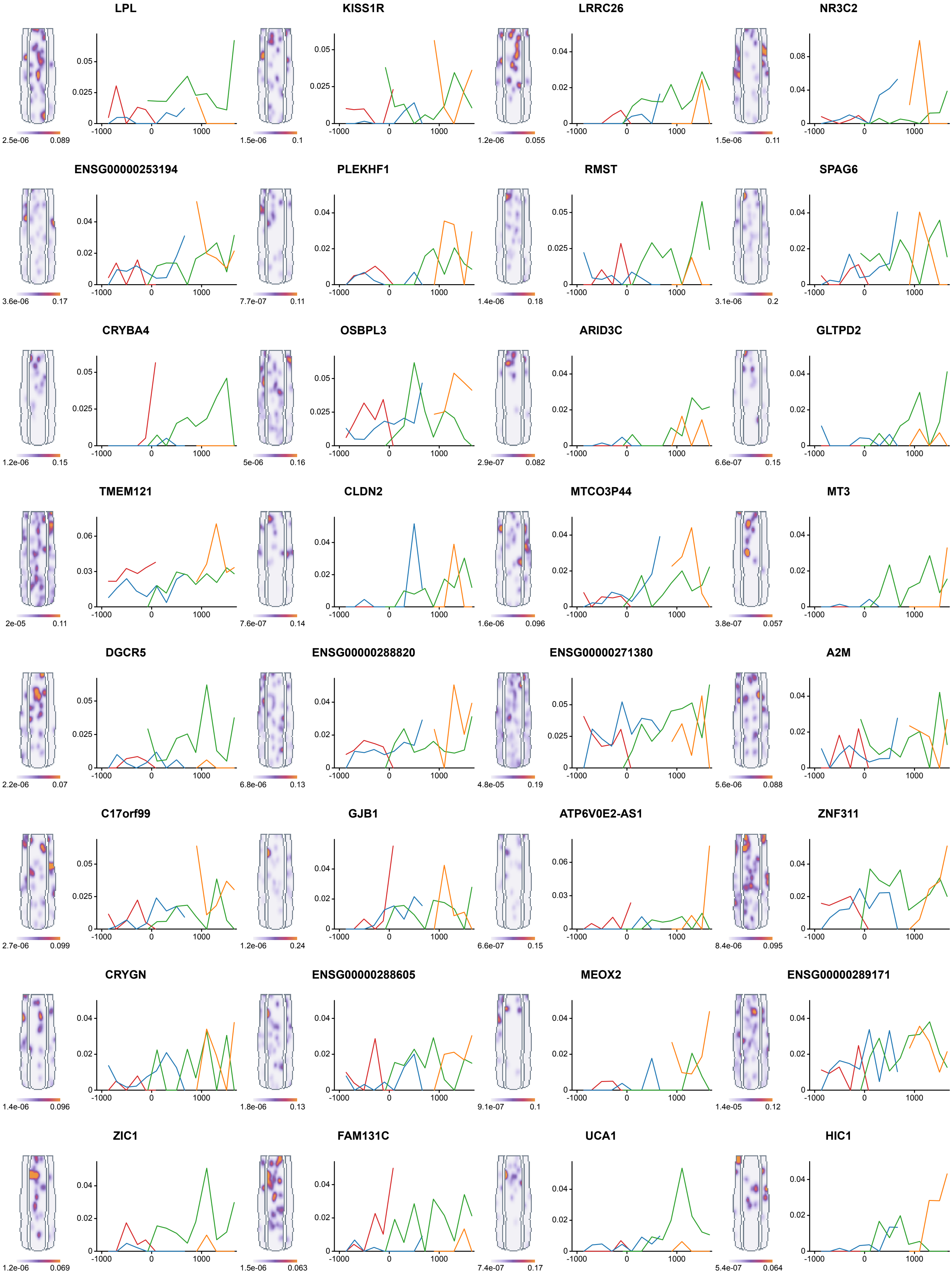

LPL
0.05 0.025 0
-1000 0 1000
2.5e-06 0.089
KISS1R
0.05 0.025 0
-1000 0 1000
1.5e-06 0.1
LRRC26
0.04 0.02 0
-1000 0 1000
1.2e-06 0.055
NR3C2
0.08 0.04 0
-1000 0 1000
1.5e-06 0.11
ENSG00000253194
0.04 0.02 0
-1000 0 1000
3.6e-06 0.17
PLEKHF1
0.04 0.02 0
-1000 0 1000
7.7e-07 0.11
RMST
0.05 0.025 0
-1000 0 1000
1.4e-06 0.18
SPAG6
0.04 0.02 0
-1000 0 1000
3.1e-06 0.2
CRYBA4
0.05 0.025 0
-1000 0 1000
1.2e-06 0.15
OSBPL3
0.05 0.025 0
-1000 0 1000
5e-06 0.16
ARID3C
0.04 0.02 0
-1000 0 1000
2.9e-07 0.082
GLTPD2
0.04 0.02 0
-1000 0 1000
6.6e-07 0.15
TMEM121
0.06 0.03 0
-1000 0 1000
2e-05 0.11
CLDN2
0.04 0.02 0
-1000 0 1000
7.6e-07 0.14
MTCO3P44
0.04 0.02 0
-1000 0 1000
1.6e-06 0.096
MT3
0.04 0.02 0
-1000 0 1000
3.8e-07 0.057
DGCR5
0.05 0.025 0
-1000 0 1000
2.2e-06 0.07
ENSG00000288820
0.04 0.02 0
-1000 0 1000
6.8e-06 0.13
ENSG00000271380
0.05 0.025 0
-1000 0 1000
4.8e-05 0.19
A2M
0.04 0.02 0
-1000 0 1000
5.6e-06 0.088
C17orf99
0.05 0.025 0
-1000 0 1000
2.7e-06 0.099
GJB1
0.04 0.02 0
-1000 0 1000
1.2e-06 0.24
ATP6V0E2-AS1
0.06 0.03 0
-1000 0 1000
6.6e-07 0.15
ZNF311
0.04 0.02 0
-1000 0 1000
8.4e-06 0.095
CRYGN
0.04 0.02 0
-1000 0 1000
1.4e-06 0.096
ENSG00000288605
0.04 0.02 0
-1000 0 1000
1.8e-06 0.13
MEOX2
0.04 0.02 0
-1000 0 1000
9.1e-07 0.1
ENSG00000289171
0.04 0.02 0
-1000 0 1000
1.4e-05 0.12
ZIC1
0.04 0.02 0
-1000 0 1000
1.2e-06 0.069
FAM131C
0.04 0.02 0
-1000 0 1000
1.5e-06 0.063
UCA1
0.04 0.02 0
-1000 0 1000
7.4e-07 0.17
HIC1
0.04 0.02 0
-1000 0 1000
5.4e-07 0.064

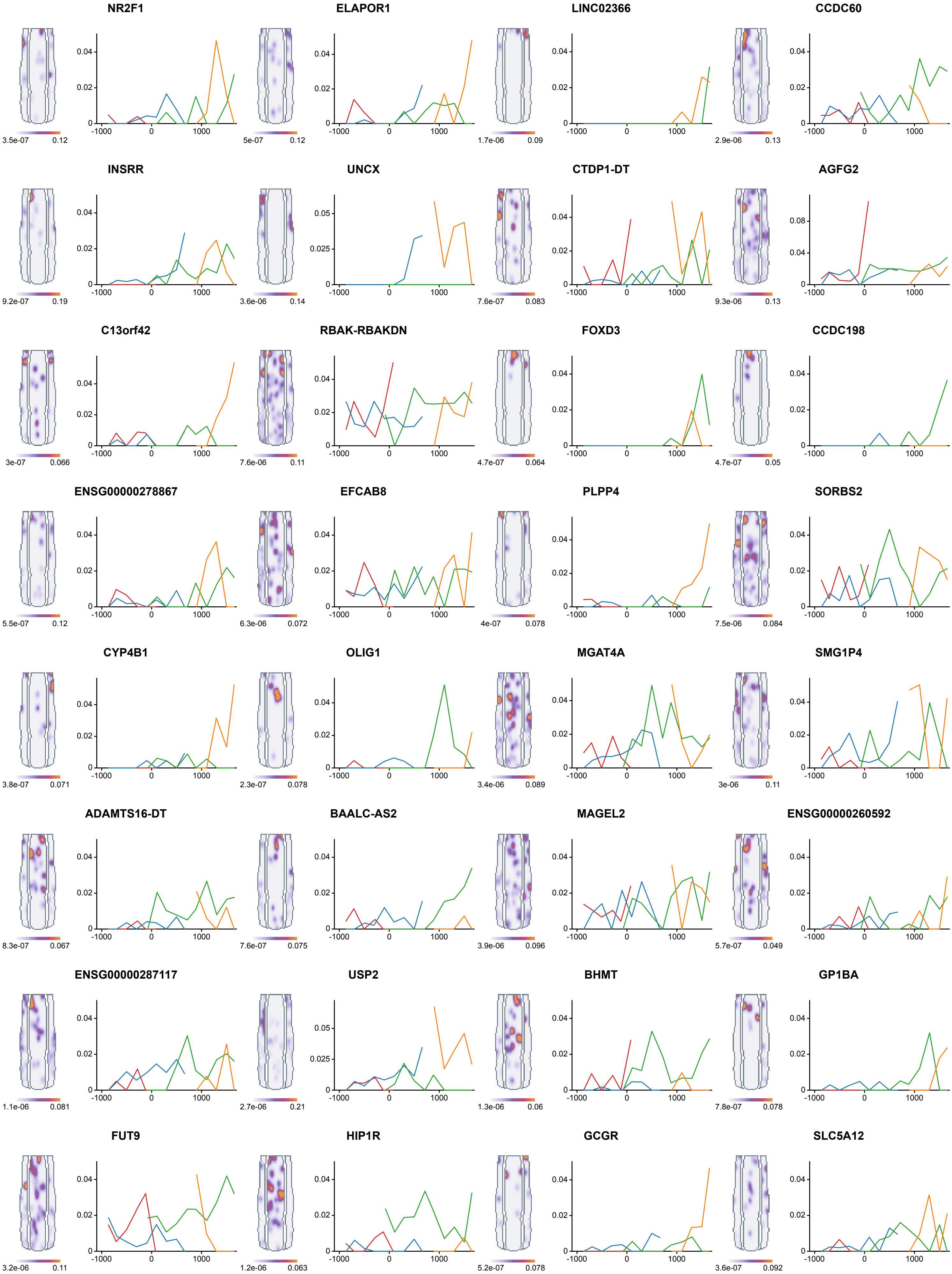

NR2F1
0.04
0.02
0
-1000 0 1000
3.5e-07 0.12
ELAPOR1
0.04
0.02
0
-1000 0 1000
5e-07 0.12
LINC02366
0.04
0.02
0
-1000 0 1000
1.7e-06 0.09
CCDC60
0.04
0.02
0
-1000 0 1000
2.9e-06 0.13
INSRR
0.04
0.02
0
-1000 0 1000
9.2e-07 0.19
UNCX
0.05
0.025
0
-1000 0 1000
3.6e-06 0.14
CTDP1-DT
0.04
0.02
0
-1000 0 1000
7.6e-07 0.083
AGFG2
0.08
0.04
0
-1000 0 1000
9.3e-06 0.13
C13orf42
0.04
0.02
0
-1000 0 1000
3e-07 0.066
RBAK-RBAKDN
0.04
0.02
0
-1000 0 1000
7.6e-06 0.11
FOXD3
0.04
0.02
0
-1000 0 1000
4.7e-07 0.064
CCDC198
0.04
0.02
0
-1000 0 1000
4.7e-07 0.05
ENSG00000278867
0.04
0.02
0
-1000 0 1000
5.5e-07 0.12
EFCAB8
0.04
0.02
0
-1000 0 1000
6.3e-06 0.072
PLPP4
0.04
0.02
0
-1000 0 1000
4e-07 0.078
SORBS2
0.04
0.02
0
-1000 0 1000
7.5e-06 0.084
CYP4B1
0.04
0.02
0
-1000 0 1000
3.8e-07 0.071
OLIG1
0.04
0.02
0
-1000 0 1000
2.3e-07 0.078
MGAT4A
0.04
0.02
0
-1000 0 1000
3.4e-06 0.089
SMG1P4
0.04
0.02
0
-1000 0 1000
3e-06 0.11
ADAMTS16-DT
0.04
0.02
0
-1000 0 1000
8.3e-07 0.067
BAALC-AS2
0.04
0.02
0
-1000 0 1000
7.6e-07 0.075
MAGEL2
0.04
0.02
0
-1000 0 1000
3.9e-06 0.096
ENSG00000260592
0.04
0.02
0
-1000 0 1000
5.7e-07 0.049
ENSG00000287117
0.04
0.02
0
-1000 0 1000
1.1e-06 0.081
USP2
0.05
0.025
0
-1000 0 1000
2.7e-06 0.21
BHMT
0.04
0.02
0
-1000 0 1000
1.3e-06 0.06
GP1BA
0.04
0.02
0
-1000 0 1000
7.8e-07 0.078
FUT9
0.04
0.02
0
-1000 0 1000
3.2e-06 0.11
HIP1R
0.04
0.02
0
-1000 0 1000
1.2e-06 0.063
GCGR
0.04
0.02
0
-1000 0 1000
5.2e-07 0.078
SLC5A12
0.04
0.02
0
-1000 0 1000
3.6e-07 0.092

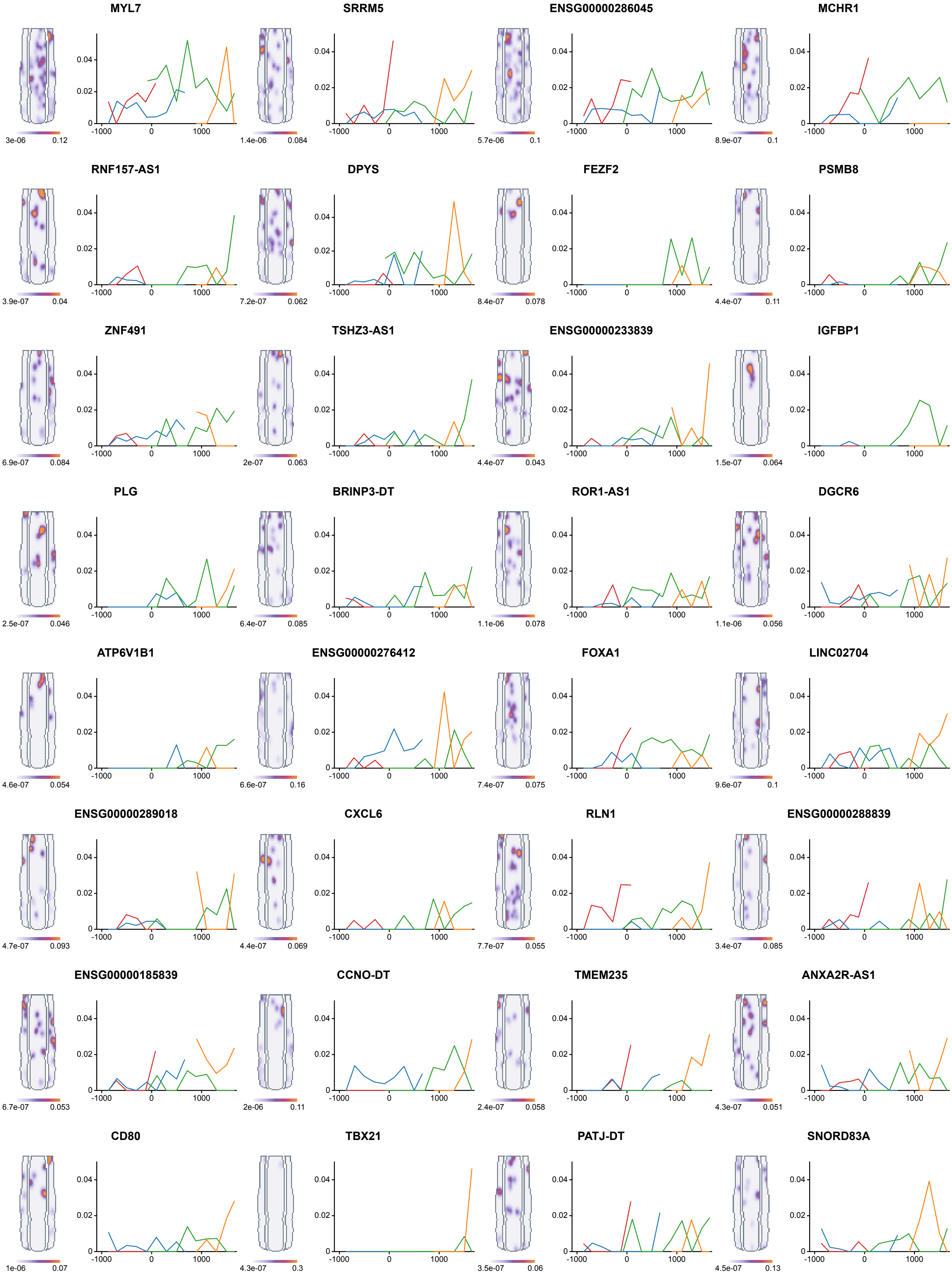

MYL7
0.04 0.02 0
-1000 0 1000
3e-06 0.12
SRRM5
0.04 0.02 0
-1000 0 1000
1.4e-06 0.084
ENSG00000286045
0.04 0.02 0
-1000 0 1000
5.7e-06 0.1
MCHR1
0.04 0.02 0
-1000 0 1000
8.9e-07 0.1
RNF157-AS1
0.04 0.02 0
-1000 0 1000
3.9e-07 0.04
DPYS
0.04 0.02 0
-1000 0 1000
7.2e-07 0.062
FEZF2
0.04 0.02 0
-1000 0 1000
8.4e-07 0.078
PSMB8
0.04 0.02 0
-1000 0 1000
4.4e-07 0.11
ZNF491
0.04 0.02 0
-1000 0 1000
6.9e-07 0.084
TSHZ3-AS1
0.04 0.02 0
-1000 0 1000
2e-07 0.063
ENSG00000233839
0.04 0.02 0
-1000 0 1000
4.4e-07 0.043
IGFBP1
0.04 0.02 0
-1000 0 1000
1.5e-07 0.064
PLG
0.04 0.02 0
-1000 0 1000
2.5e-07 0.046
BRINP3-DT
0.04 0.02 0
-1000 0 1000
6.4e-07 0.085
ROR1-AS1
0.04 0.02 0
-1000 0 1000
1.1e-06 0.078
DGCR6
0.04 0.02 0
-1000 0 1000
1.1e-06 0.056
ATP6V1B1
0.04 0.02 0
-1000 0 1000
4.6e-07 0.054
ENSG00000276412
0.04 0.02 0
-1000 0 1000
6.6e-07 0.16
FOXA1
0.04 0.02 0
-1000 0 1000
7.4e-07 0.075
LINC02704
0.04 0.02 0
-1000 0 1000
9.6e-07 0.1
ENSG00000289018
0.04 0.02 0
-1000 0 1000
4.7e-07 0.093
CXCL6
0.04 0.02 0
-1000 0 1000
4.4e-07 0.069
RLN1
0.04 0.02 0
-1000 0 1000
7.7e-07 0.055
ENSG00000288839
0.04 0.02 0
-1000 0 1000
3.4e-07 0.085
ENSG00000185839
0.04 0.02 0
-1000 0 1000
6.7e-07 0.053
CCNO-DT
0.04 0.02 0
-1000 0 1000
2e-06 0.11
TMEM235
0.04 0.02 0
-1000 0 1000
2.4e-07 0.058
ANXA2R-AS1
0.04 0.02 0
-1000 0 1000
4.3e-07 0.051
CD80
0.04 0.02 0
-1000 0 1000
1e-06 0.07
TBX21
0.04 0.02 0
-1000 0 1000
4.3e-07 0.3
PATJ-DT
0.04 0.02 0
-1000 0 1000
3.5e-07 0.06
SNORD83A
0.04 0.02 0
-1000 0 1000
4.5e-07 0.13

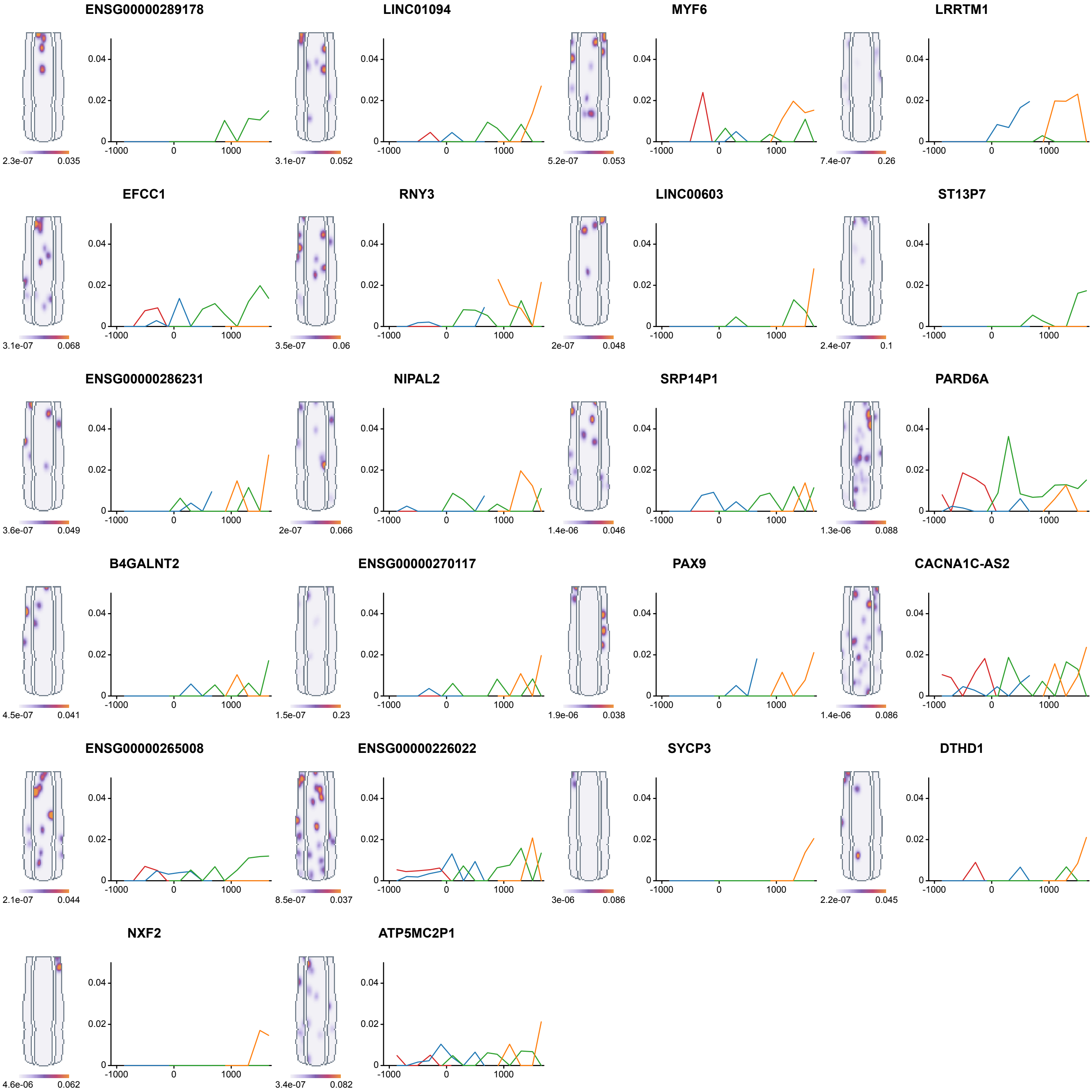

ENSG00000289178
0.04
0.02
0
-1000 0 1000
2.3e-07 0.035
LINC01094
0.04
0.02
0
-1000 0 1000
3.1e-07 0.052
MYF6
0.04
0.02
0
-1000 0 1000
5.2e-07 0.053
LRRTM1
0.04
0.02
0
-1000 0 1000
7.4e-07 0.26
EFCC1
0.04
0.02
0
-1000 0 1000
3.1e-07 0.068
RNY3
0.04
0.02
0
-1000 0 1000
3.5e-07 0.06
LINC00603
0.04
0.02
0
-1000 0 1000
2e-07 0.048
ST13P7
0.04
0.02
0
-1000 0 1000
2.4e-07 0.1
ENSG00000286231
0.04
0.02
0
-1000 0 1000
3.6e-07 0.049
NIPAL2
0.04
0.02
0
-1000 0 1000
2e-07 0.066
SRP14P1
0.04
0.02
0
-1000 0 1000
1.4e-06 0.046
PARD6A
0.04
0.02
0
-1000 0 1000
1.3e-06 0.088
B4GALNT2
0.04
0.02
0
-1000 0 1000
4.5e-07 0.041
ENSG00000270117
0.04
0.02
0
-1000 0 1000
1.5e-07 0.23
PAX9
0.04
0.02
0
-1000 0 1000
1.9e-06 0.038
CACNA1C-AS2
0.04
0.02
0
-1000 0 1000
1.4e-06 0.086
ENSG00000265008
0.04
0.02
0
-1000 0 1000
2.1e-07 0.044
ENSG00000226022
0.04
0.02
0
-1000 0 1000
8.5e-07 0.037
SYCP3
0.04
0.02
0
-1000 0 1000
3e-06 0.086
DTHD1
0.04
0.02
0
-1000 0 1000
2.2e-07 0.045
NXF2
0.04
0.02
0
-1000 0 1000
4.6e-06 0.062
ATP5MC2P1
0.04
0.02
0
-1000 0 1000
3.4e-07 0.082
