## Supplemental Files 1-4 for "A tissue stiffness gradient patterns progenitor movements of the posterior body axis": Hernandez_et_al_Supplementary_File3.pdf

### Supplmentary file 3:
Chicken 10 somite embryo data, increasing gradient.

### A tissue stiffness gradient patterns progenitor movements of the posterior body axis.


Ana R. Hernandez-Rodriguez[1,2], Kiara H.Y. Kok[1,2], Joana M. N. Vidigueira[1,2], Alexander Winkel[2], Zekun Wu[3], Yisha Lan[1,2], Olivia C. Wells[1], Ameera Cunningham[2], Lucas Bray[1], Adam J. Reid[1], Leqian Yu[3], Kristian Franze[2,4,5], Fengzhu Xiong[1,2,6,*]

[1]Gurdon Institute, University of Cambridge, Cambridge, UK
[2]Department of Physiology, Development and Neuroscience, University of Cambridge, Cambridge, UK
[3]Institute of Zoology, Chinese Academy of Sciences, Beijing, China
[4]Friedrich-Alexander-Universität Erlangen-Nürnberg, Erlangen, Germany
[5]Max-Planck-Zentrum für Physik und Medizin, Erlangen, Germany
[6]Lead contact

*correspondence: fx220@cam.ac.uk


Here we present all identified genes with an increasing gradient of expression, from anterior to posterior, in chicken 10 somite embryo data. The graphs below show the spatial distribution of neural (green), somites (yellow), presomitic mesoderm (PSM, blue) and neuromesodermal prgenitors (NMP, red). The x axis is the relative position is z, from anterior to posterior in the tissue. The y axis represents mean expression (log-normalised). Genes are listed by steepness of expression gradient.

Tissue reference for expression maps

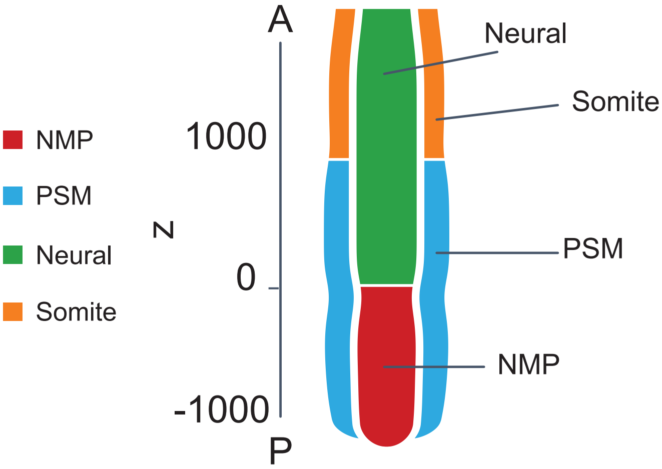

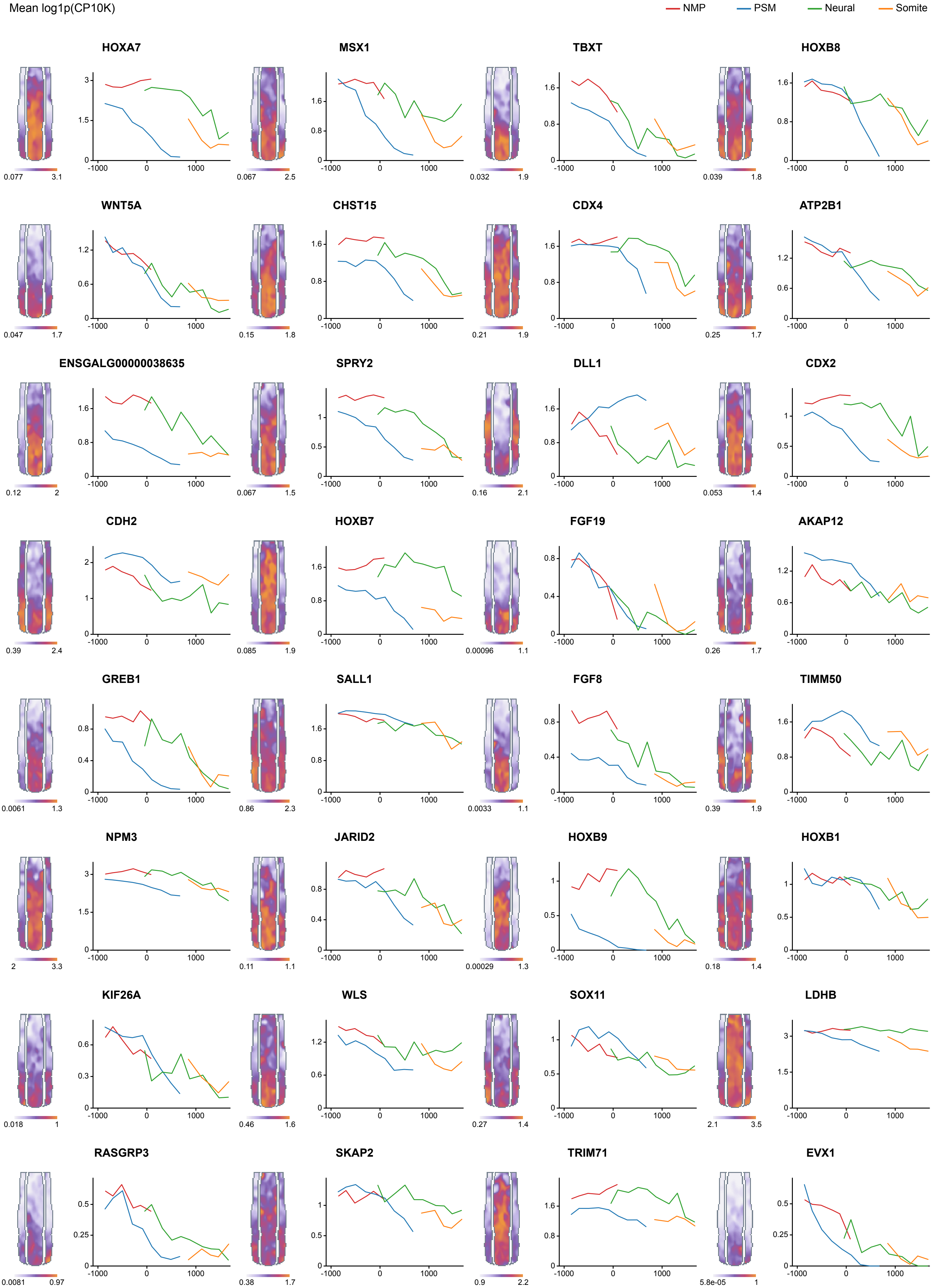

Mean log1p(CP10K)
NMP
PSM
Neural
Somite
HOXA7
3
1.5
0
-1000 0 1000
0.077 3.1
MSX1
1.6
0.8
0
-1000 0 1000
0.067 2.5
TBXT
1.6
0.8
0
-1000 0 1000
0.032 1.9
HOXB8
1.6
0.8
0
-1000 0 1000
0.039 1.8
WNT5A
1.2
0.6
0
-1000 0 1000
0.047 1.7
CHST15
1.6
0.8
0
-1000 0 1000
0.15 1.8
CDX4
1.6
0.8
0
-1000 0 1000
0.21 1.9
ATP2B1
1.2
0.6
0
-1000 0 1000
0.25 1.7
ENSGALG00000038635
1.6
0.8
0
-1000 0 1000
0.12 2
SPRY2
1
0.5
0
-1000 0 1000
0.067 1.5
DLL1
1.6
0.8
0
-1000 0 1000
0.16 2.1
CDX2
1
0.5
0
-1000 0 1000
0.053 1.4
CDH2
2
1
0
-1000 0 1000
0.39 2.4
HOXB7
1.6
0.8
0
-1000 0 1000
0.085 1.9
FGF19
0.8
0.4
0
-1000 0 1000
0.00096 1.1
AKAP12
1.2
0.6
0
-1000 0 1000
0.26 1.7
GREB1
0.8
0.4
0
-1000 0 1000
0.0061 1.3
SALL1
1.6
0.8
0
-1000 0 1000
0.86 2.3
FGF8
0.8
0.4
0
-1000 0 1000
0.0033 1.1
TIMM50
1.6
0.8
0
-1000 0 1000
0.39 1.9
NPM3
3
1.5
0
-1000 0 1000
2 3.3
JARID2
0.8
0.4
0
-1000 0 1000
0.11 1.1
HOXB9
1
0.5
0
-1000 0 1000
0.00029 1.3
HOXB1
1
0.5
0
-1000 0 1000
0.18 1.4
KIF26A
0.6
0.3
0
-1000 0 1000
0.018 1
WLS
1.2
0.6
0
-1000 0 1000
0.46 1.6
SOX11
1
0.5
0
-1000 0 1000
0.27 1.4
LDHB
3
1.5
0
-1000 0 1000
2.1 3.5
RASGRP3
0.5
0.25
0
-1000 0 1000
0.0081 0.97
SKAP2
1
0.5
0
-1000 0 1000
0.38 1.7
TRIM71
1.6
0.8
0
-1000 0 1000
0.9 2.2
EVX1
0.5
0.25
0
-1000 0 1000
5.8e-05 1

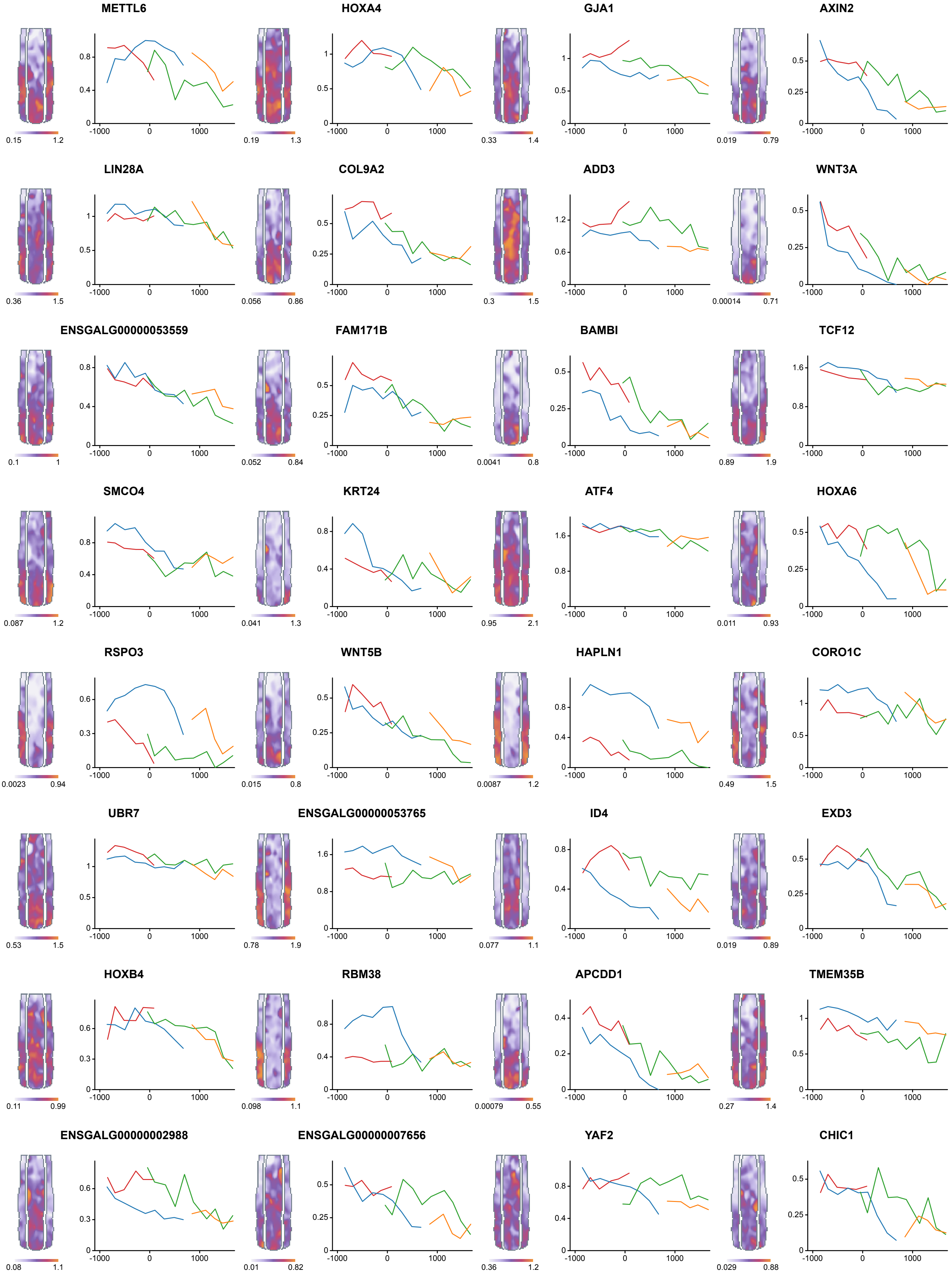

METTL6
0.8 0.4 0
-1000 0 1000
0.15 1.2
HOXA4
1 0.5 0
-1000 0 1000
0.19 1.3
GJA1
1 0.5 0
-1000 0 1000
0.33 1.4
AXIN2
0.5 0.25 0
-1000 0 1000
0.019 0.79
LIN28A
1 0.5 0
-1000 0 1000
0.36 1.5
COL9A2
0.5 0.25 0
-1000 0 1000
0.056 0.86
ADD3
1.2 0.6 0
-1000 0 1000
0.3 1.5
WNT3A
0.5 0.25 0
-1000 0 1000
0.00014 0.71
ENSGALG00000053559
0.8 0.4 0
-1000 0 1000
0.1 1
FAM171B
0.5 0.25 0
-1000 0 1000
0.052 0.84
BAMBI
0.5 0.25 0
-1000 0 1000
0.0041 0.8
TCF12
1.6 0.8 0
-1000 0 1000
0.89 1.9
SMCO4
0.8 0.4 0
-1000 0 1000
0.087 1.2
KRT24
0.8 0.4 0
-1000 0 1000
0.041 1.3
ATF4
1.6 0.8 0
-1000 0 1000
0.95 2.1
HOXA6
0.5 0.25 0
-1000 0 1000
0.011 0.93
RSPO3
0.6 0.3 0
-1000 0 1000
0.0023 0.94
WNT5B
0.5 0.25 0
-1000 0 1000
0.015 0.8
HAPLN1
0.8 0.4 0
-1000 0 1000
0.0087 1.2
CORO1C
1 0.5 0
-1000 0 1000
0.49 1.5
UBR7
1 0.5 0
-1000 0 1000
0.53 1.5
ENSGALG00000053765
1.6 0.8 0
-1000 0 1000
0.78 1.9
ID4
0.8 0.4 0
-1000 0 1000
0.077 1.1
EXD3
0.5 0.25 0
-1000 0 1000
0.019 0.89
HOXB4
0.6 0.3 0
-1000 0 1000
0.11 0.99
RBM38
0.8 0.4 0
-1000 0 1000
0.098 1.1
APCDD1
0.4 0.2 0
-1000 0 1000
0.00079 0.55
TMEM35B
1 0.5 0
-1000 0 1000
0.27 1.4
ENSGALG00000002988
0.6 0.3 0
-1000 0 1000
0.08 1.1
ENSGALG00000007656
0.5 0.25 0
-1000 0 1000
0.01 0.82
YAF2
0.8 0.4 0
-1000 0 1000
0.36 1.2
CHIC1
0.5 0.25 0
-1000 0 1000
0.029 0.88

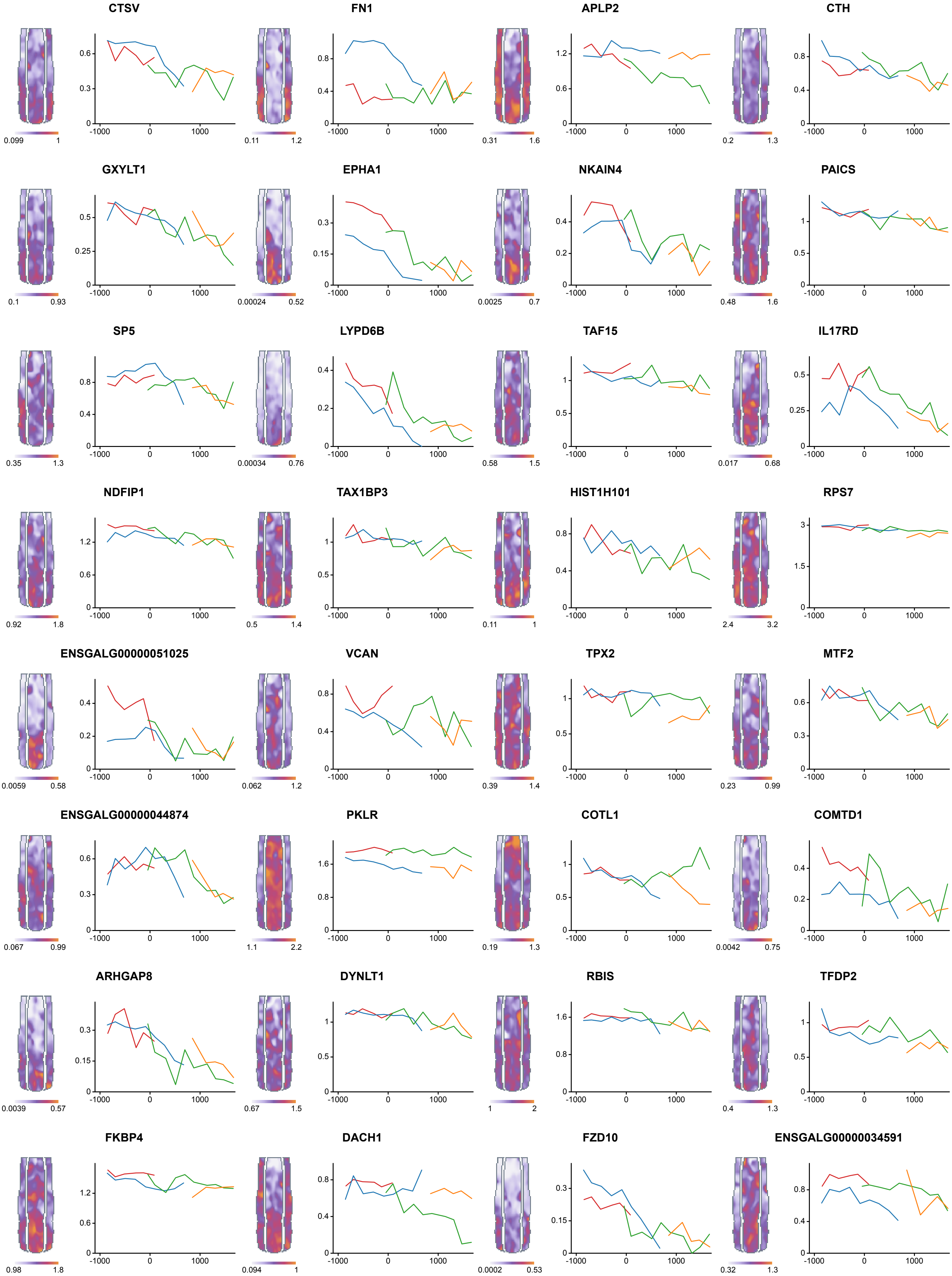

CTSV
0.6
0.3
0
-1000 0 1000
0.099 1
FN1
0.8
0.4
0
-1000 0 1000
0.11 1.2
APLP2
1.2
0.6
0
-1000 0 1000
0.31 1.6
CTH
0.8
0.4
0
-1000 0 1000
0.2 1.3
GXYLT1
0.5
0.25
0
-1000 0 1000
0.1 0.93
EPHA1
0.3
0.15
0
-1000 0 1000
0.00024 0.52
NKAIN4
0.4
0.2
0
-1000 0 1000
0.0025 0.7
PAICS
1
0.5
0
-1000 0 1000
0.48 1.6
SP5
0.8
0.4
0
-1000 0 1000
0.35 1.3
LYPD6B
0.4
0.2
0
-1000 0 1000
0.00034 0.76
TAF15
1
0.5
0
-1000 0 1000
0.58 1.5
IL17RD
0.5
0.25
0
-1000 0 1000
0.017 0.68
NDFIP1
1.2
0.6
0
-1000 0 1000
0.92 1.8
TAX1BP3
1
0.5
0
-1000 0 1000
0.5 1.4
HIST1H101
0.8
0.4
0
-1000 0 1000
0.11 1
RPS7
3
1.5
0
-1000 0 1000
2.4 3.2
ENSGALG00000051025
0.4
0.2
0
-1000 0 1000
0.0059 0.58
VCAN
0.8
0.4
0
-1000 0 1000
0.062 1.2
TPX2
1
0.5
0
-1000 0 1000
0.39 1.4
MTF2
0.6
0.3
0
-1000 0 1000
0.23 0.99
ENSGALG00000044874
0.6
0.3
0
-1000 0 1000
0.067 0.99
PKLR
1.6
0.8
0
-1000 0 1000
1.1 2.2
COTL1
1
0.5
0
-1000 0 1000
0.19 1.3
COMTD1
0.4
0.2
0
-1000 0 1000
0.0042 0.75
ARHGAP8
0.3
0.15
0
-1000 0 1000
0.0039 0.57
DYNLT1
1
0.5
0
-1000 0 1000
0.67 1.5
RBIS
1.6
0.8
0
-1000 0 1000
1 2
TFDP2
1
0.5
0
-1000 0 1000
0.4 1.3
FKBP4
1.2
0.6
0
-1000 0 1000
0.98 1.8
DACH1
0.8
0.4
0
-1000 0 1000
0.094 1
FZD10
0.3
0.15
0
-1000 0 1000
0.0002 0.53
ENSGALG00000034591
0.8
0.4
0
-1000 0 1000
0.32 1.3

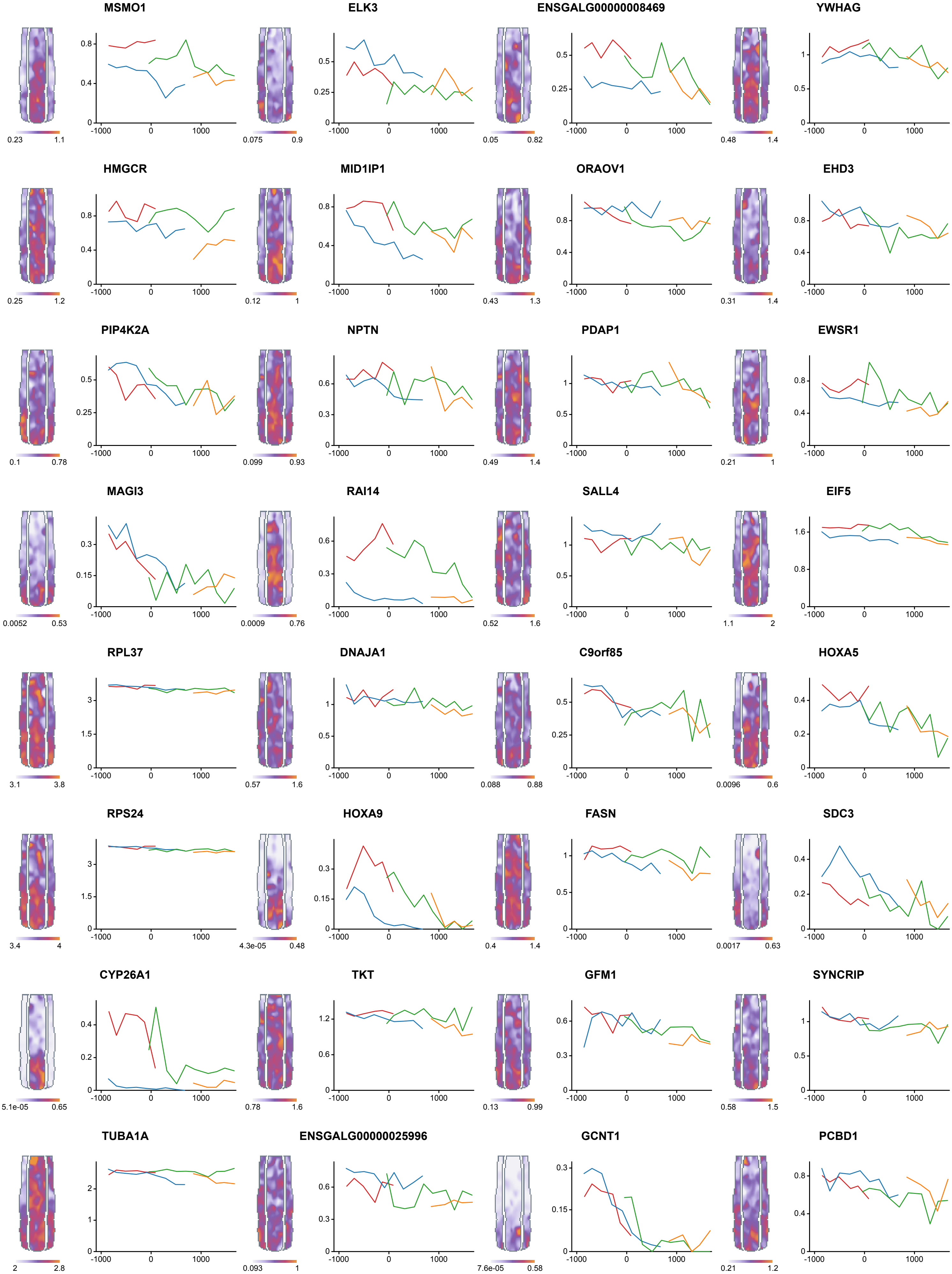

MSMO1
0.8 0.4 0
-1000 0 1000
0.23 1.1
ELK3
0.5 0.25 0
-1000 0 1000
0.075 0.9
ENSGALG00000008469
0.5 0.25 0
-1000 0 1000
0.05 0.82
YWHAG
1 0.5 0
-1000 0 1000
0.48 1.4
HMGCR
0.8 0.4 0
-1000 0 1000
0.25 1.2
MID1IP1
0.8 0.4 0
-1000 0 1000
0.12 1
ORAOV1
0.8 0.4 0
-1000 0 1000
0.43 1.3
EHD3
0.8 0.4 0
-1000 0 1000
0.31 1.4
PIP4K2A
0.5 0.25 0
-1000 0 1000
0.1 0.78
NPTN
0.6 0.3 0
-1000 0 1000
0.099 0.93
PDAP1
1 0.5 0
-1000 0 1000
0.49 1.4
EWSR1
0.8 0.4 0
-1000 0 1000
0.21 1
MAGI3
0.3 0.15 0
-1000 0 1000
0.0052 0.53
RAI14
0.6 0.3 0
-1000 0 1000
0.0009 0.76
SALL4
1 0.5 0
-1000 0 1000
0.52 1.6
EIF5
1.6 0.8 0
-1000 0 1000
1.1 2
RPL37
3 1.5 0
-1000 0 1000
3.1 3.8
DNAJA1
1 0.5 0
-1000 0 1000
0.57 1.6
C9orf85
0.5 0.25 0
-1000 0 1000
0.088 0.88
HOXA5
0.4 0.2 0
-1000 0 1000
0.0096 0.6
RPS24
3 1.5 0
-1000 0 1000
3.4 4
HOXA9
0.3 0.15 0
-1000 0 1000
4.3e-05 0.48
FASN
1 0.5 0
-1000 0 1000
0.4 1.4
SDC3
0.4 0.2 0
-1000 0 1000
0.0017 0.63
CYP26A1
0.4 0.2 0
-1000 0 1000
5.1e-05 0.65
TKT
1.2 0.6 0
-1000 0 1000
0.78 1.6
GFM1
0.6 0.3 0
-1000 0 1000
0.13 0.99
SYNCRIP
1 0.5 0
-1000 0 1000
0.58 1.5
TUBA1A
2 1 0
-1000 0 1000
2 2.8
ENSGALG00000025996
0.6 0.3 0
-1000 0 1000
0.093 1
GCNT1
0.3 0.15 0
-1000 0 1000
7.6e-05 0.58
PCBD1
0.8 0.4 0
-1000 0 1000
0.21 1.2

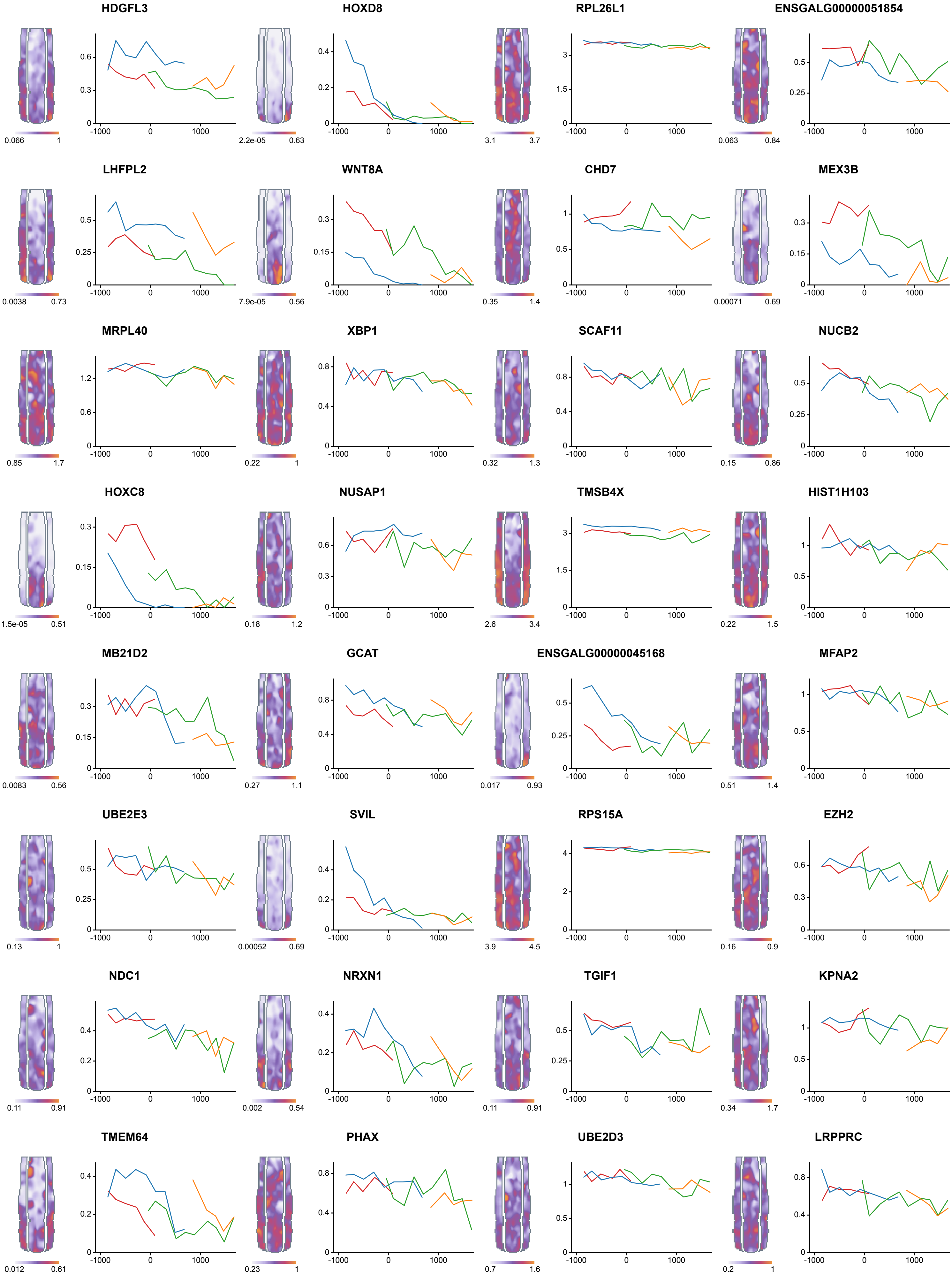

HDGFL3
0, 0.3, 0.6
-1000, 0, 1000
0.066 1
HOXD8
0, 0.2, 0.4
-1000, 0, 1000
2.2e-05 0.63
RPL26L1
0, 1.5, 3
-1000, 0, 1000
3.1 3.7
ENSGALG00000051854
0, 0.25, 0.5
-1000, 0, 1000
0.063 0.84
LHFPL2
0, 0.25, 0.5
-1000, 0, 1000
0.0038 0.73
WNT8A
0, 0.15, 0.3
-1000, 0, 1000
7.9e-05 0.56
CHD7
0, 0.5, 1
-1000, 0, 1000
0.35 1.4
MEX3B
0, 0.15, 0.3
-1000, 0, 1000
0.00071 0.69
MRPL40
0, 0.6, 1.2
-1000, 0, 1000
0.85 1.7
XBP1
0, 0.4, 0.8
-1000, 0, 1000
0.22 1
SCAF11
0, 0.4, 0.8
-1000, 0, 1000
0.32 1.3
NUCB2
0, 0.25, 0.5
-1000, 0, 1000
0.15 0.86
HOXC8
0, 0.15, 0.3
-1000, 0, 1000
1.5e-05 0.51
NUSAP1
0, 0.3, 0.6
-1000, 0, 1000
0.18 1.2
TMSB4X
0, 1.5, 3
-1000, 0, 1000
2.6 3.4
HIST1H103
0, 0.5, 1
-1000, 0, 1000
0.22 1.5
MB21D2
0, 0.15, 0.3
-1000, 0, 1000
0.0083 0.56
GCAT
0, 0.4, 0.8
-1000, 0, 1000
0.27 1.1
ENSGALG00000045168
0, 0.25, 0.5
-1000, 0, 1000
0.017 0.93
MFAP2
0, 0.5, 1
-1000, 0, 1000
0.51 1.4
UBE2E3
0, 0.25, 0.5
-1000, 0, 1000
0.13 1
SVIL
0, 0.2, 0.4
-1000, 0, 1000
0.00052 0.69
RPS15A
0, 2, 4
-1000, 0, 1000
3.9 4.5
EZH2
0, 0.3, 0.6
-1000, 0, 1000
0.16 0.9
NDC1
0, 0.2, 0.4
-1000, 0, 1000
0.11 0.91
NRXN1
0, 0.2, 0.4
-1000, 0, 1000
0.002 0.54
TGIF1
0, 0.25, 0.5
-1000, 0, 1000
0.11 0.91
KPNA2
0, 0.5, 1
-1000, 0, 1000
0.34 1.7
TMEM64
0, 0.2, 0.4
-1000, 0, 1000
0.012 0.61
PHAX
0, 0.4, 0.8
-1000, 0, 1000
0.23 1
UBE2D3
0, 0.5, 1
-1000, 0, 1000
0.7 1.6
LRPPRC
0, 0.4, 0.8
-1000, 0, 1000
0.2 1

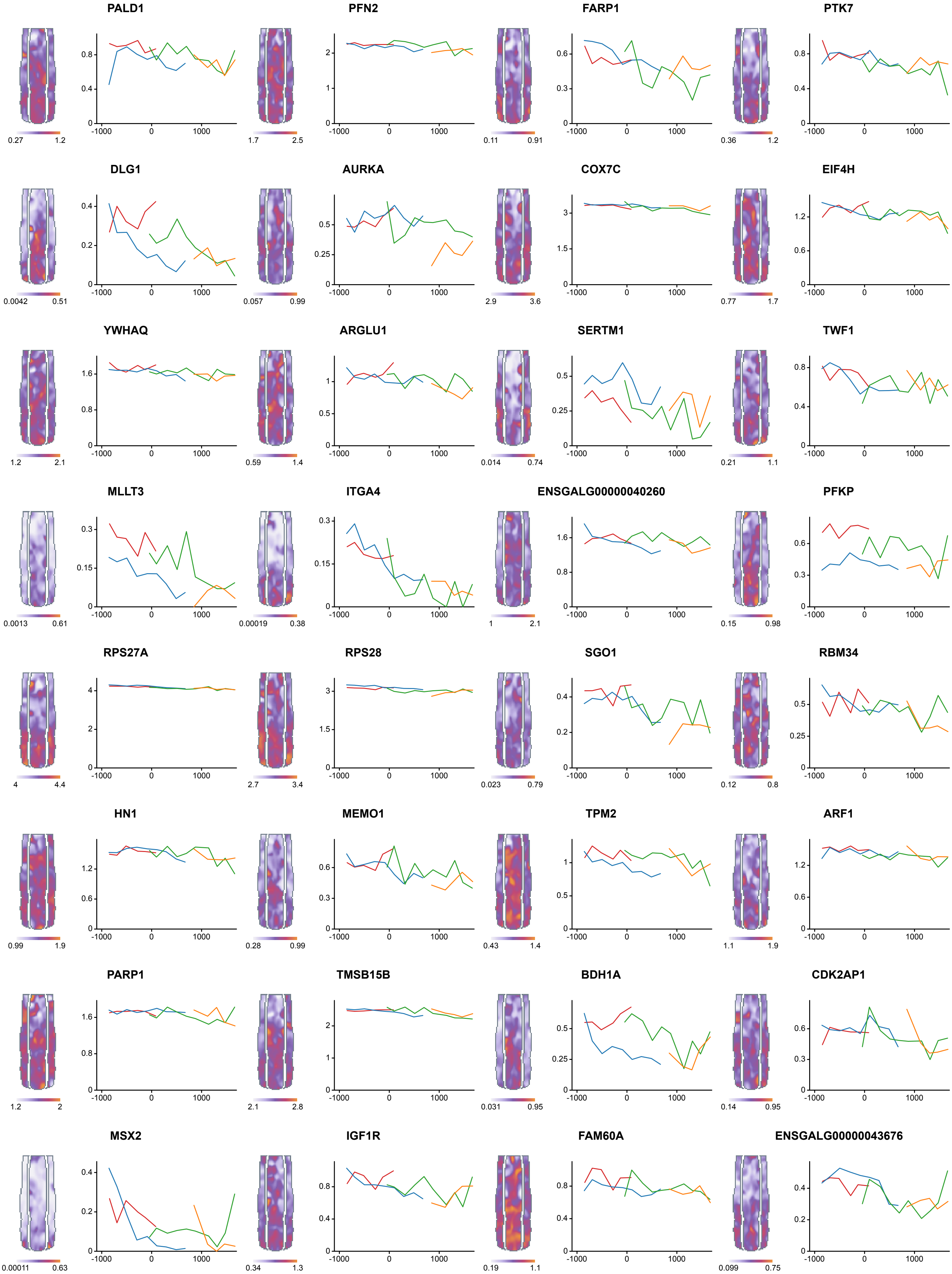

PALD1
0.8 0.4 0
-1000 0 1000
0.27 1.2

PFN2
2 1 0
-1000 0 1000
1.7 2.5

FARP1
0.6 0.3 0
-1000 0 1000
0.11 0.91

PTK7
0.8 0.4 0
-1000 0 1000
0.36 1.2

DLG1
0.4 0.2 0
-1000 0 1000
0.0042 0.51

AURKA
0.5 0.25 0
-1000 0 1000
0.057 0.99

COX7C
3 1.5 0
-1000 0 1000
2.9 3.6

EIF4H
1.2 0.6 0
-1000 0 1000
0.77 1.7

YWHAQ
1.6 0.8 0
-1000 0 1000
1.2 2.1

ARGLU1
1 0.5 0
-1000 0 1000
0.59 1.4

SERTM1
0.5 0.25 0
-1000 0 1000
0.014 0.74

TWF1
0.8 0.4 0
-1000 0 1000
0.21 1.1

MLLT3
0.3 0.15 0
-1000 0 1000
0.0013 0.61

ITGA4
0.3 0.15 0
-1000 0 1000
0.00019 0.38

ENSGALG00000040260
1.6 0.8 0
-1000 0 1000
1 2.1

PFKP
0.6 0.3 0
-1000 0 1000
0.15 0.98

RPS27A
4 2 0
-1000 0 1000
4 4.4

RPS28
3 1.5 0
-1000 0 1000
2.7 3.4

SGO1
0.4 0.2 0
-1000 0 1000
0.023 0.79

RBM34
0.5 0.25 0
-1000 0 1000
0.12 0.8

HN1
1.2 0.6 0
-1000 0 1000
0.99 1.9

MEMO1
0.6 0.3 0
-1000 0 1000
0.28 0.99

TPM2
1 0.5 0
-1000 0 1000
0.43 1.4

ARF1
1.2 0.6 0
-1000 0 1000
1.1 1.9

PARP1
1.6 0.8 0
-1000 0 1000
1.2 2

TMSB15B
2 1 0
-1000 0 1000
2.1 2.8

BDH1A
0.5 0.25 0
-1000 0 1000
0.031 0.95

CDK2AP1
0.6 0.3 0
-1000 0 1000
0.14 0.95

MSX2
0.4 0.2 0
-1000 0 1000
0.00011 0.63

IGF1R
0.8 0.4 0
-1000 0 1000
0.34 1.3

FAM60A
0.8 0.4 0
-1000 0 1000
0.19 1.1

ENSGALG00000043676
0.4 0.2 0
-1000 0 1000
0.099 0.75

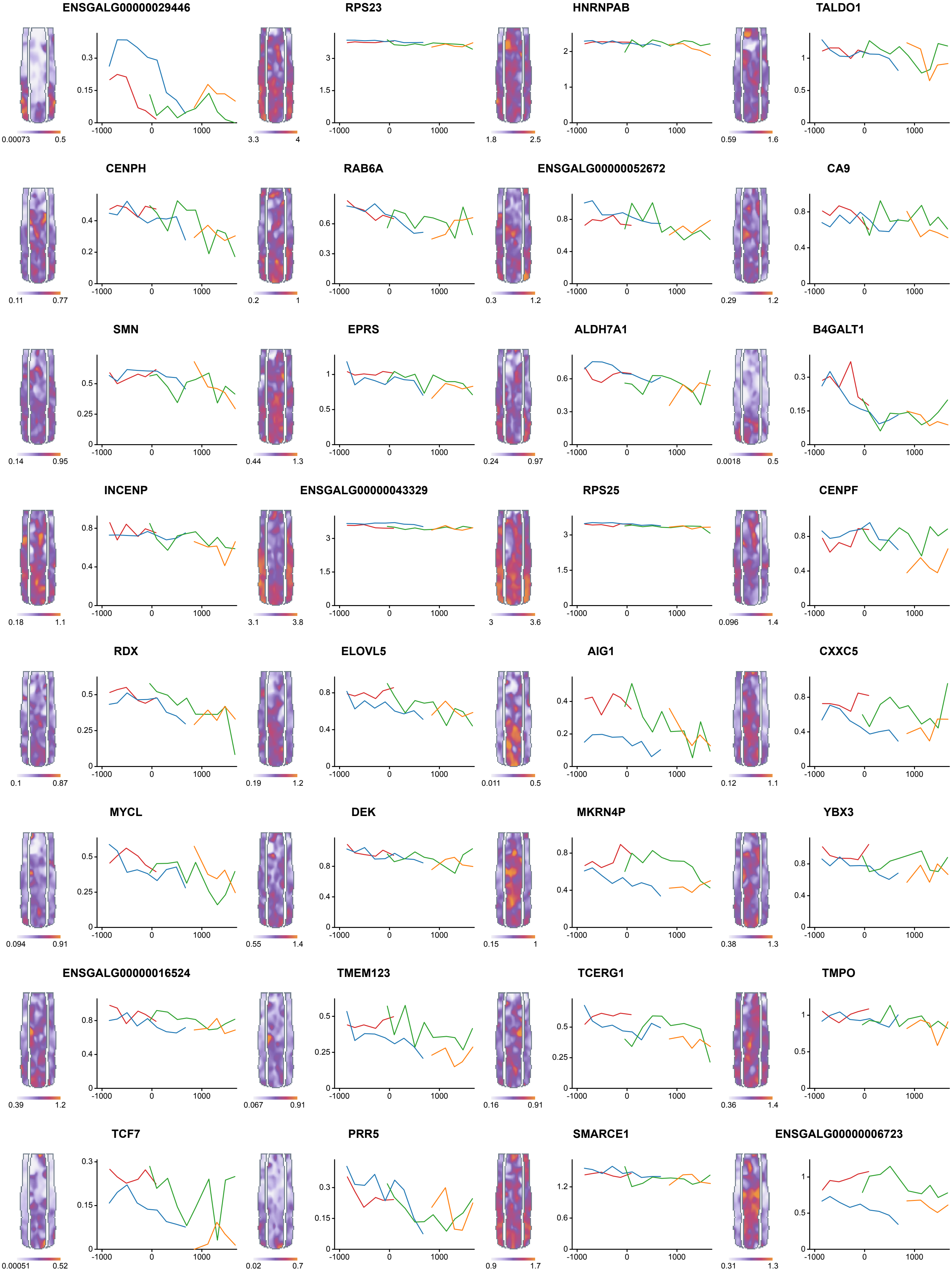

ENSGALG00000029446
0.3
0.15
0
-1000 0 1000
0.00073 0.5
RPS23
3
1.5
0
-1000 0 1000
3.3 4
HNRNPAB
2
1
0
-1000 0 1000
1.8 2.5
TALDO1
1
0.5
0
-1000 0 1000
0.59 1.6
CENPH
0.4
0.2
0
-1000 0 1000
0.11 0.77
RAB6A
0.6
0.3
0
-1000 0 1000
0.2 1
ENSGALG00000052672
0.8
0.4
0
-1000 0 1000
0.3 1.2
CA9
0.8
0.4
0
-1000 0 1000
0.29 1.2
SMN
0.5
0.25
0
-1000 0 1000
0.14 0.95
EPRS
1
0.5
0
-1000 0 1000
0.44 1.3
ALDH7A1
0.6
0.3
0
-1000 0 1000
0.24 0.97
B4GALT1
0.3
0.15
0
-1000 0 1000
0.0018 0.5
INCENP
0.8
0.4
0
-1000 0 1000
0.18 1.1
ENSGALG00000043329
3
1.5
0
-1000 0 1000
3.1 3.8
RPS25
3
1.5
0
-1000 0 1000
3 3.6
CENPF
0.8
0.4
0
-1000 0 1000
0.096 1.4
RDX
0.5
0.25
0
-1000 0 1000
0.1 0.87
ELOVL5
0.8
0.4
0
-1000 0 1000
0.19 1.2
AIG1
0.4
0.2
0
-1000 0 1000
0.011 0.5
CXXC5
0.8
0.4
0
-1000 0 1000
0.12 1.1
MYCL
0.5
0.25
0
-1000 0 1000
0.094 0.91
DEK
0.8
0.4
0
-1000 0 1000
0.55 1.4
MKRN4P
0.8
0.4
0
-1000 0 1000
0.15 1
YBX3
0.8
0.4
0
-1000 0 1000
0.38 1.3
ENSGALG00000016524
0.8
0.4
0
-1000 0 1000
0.39 1.2
TMEM123
0.5
0.25
0
-1000 0 1000
0.067 0.91
TCERG1
0.5
0.25
0
-1000 0 1000
0.16 0.91
TMPO
1
0.5
0
-1000 0 1000
0.36 1.4
TCF7
0.3
0.15
0
-1000 0 1000
0.00051 0.52
PRR5
0.3
0.15
0
-1000 0 1000
0.02 0.7
SMARCE1
1.2
0.6
0
-1000 0 1000
0.9 1.7
ENSGALG00000006723
1
0.5
0
-1000 0 1000
0.31 1.3

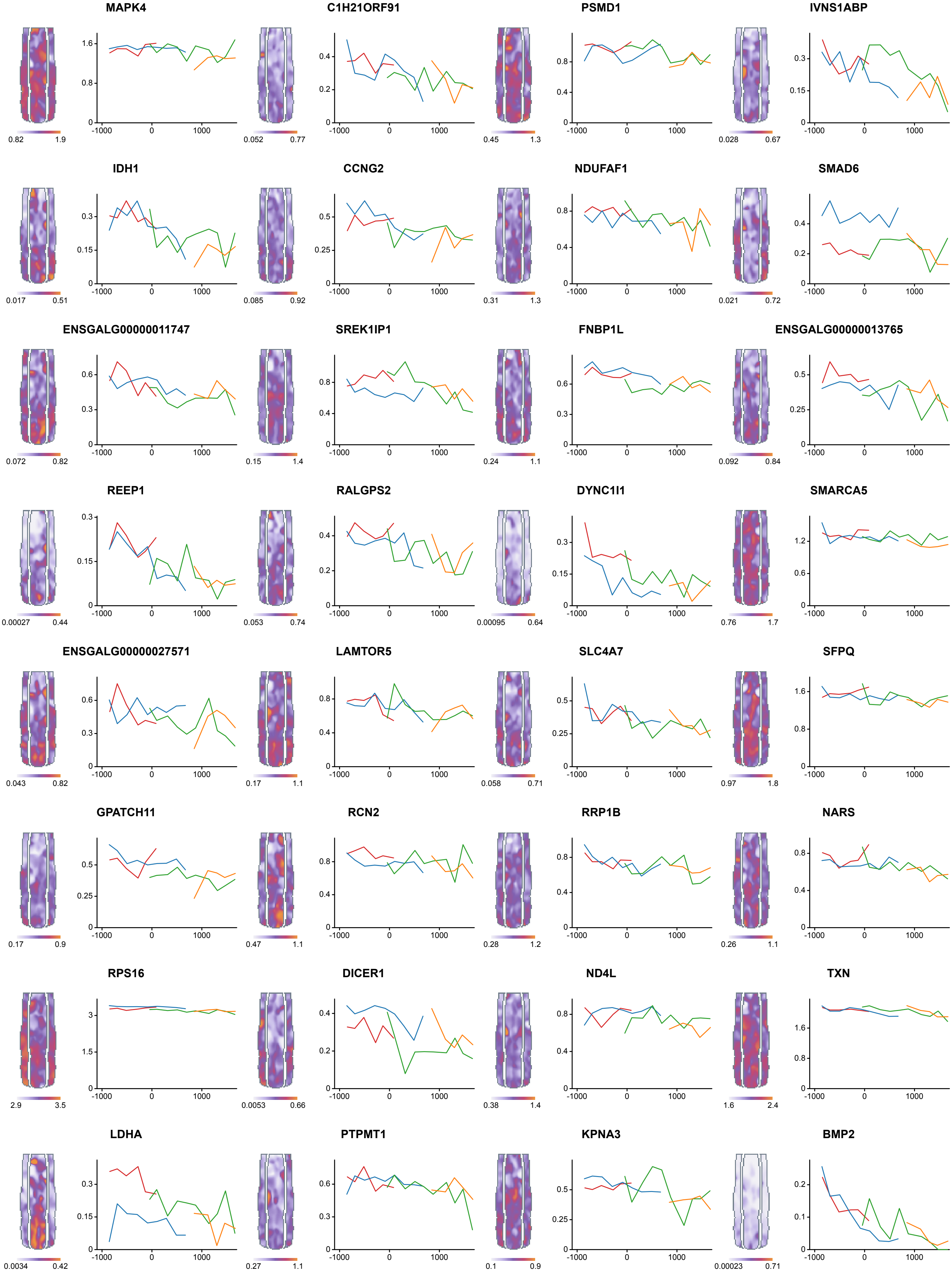

MAPK4
1.6
0.8
0
-1000 0 1000
0.82 1.9

C1H21ORF91
0.4
0.2
0
-1000 0 1000
0.052 0.77

PSMD1
0.8
0.4
0
-1000 0 1000
0.45 1.3

IVNS1ABP
0.3
0.15
0
-1000 0 1000
0.028 0.67

IDH1
0.3
0.15
0
-1000 0 1000
0.017 0.51

CCNG2
0.5
0.25
0
-1000 0 1000
0.085 0.92

NDUFAF1
0.8
0.4
0
-1000 0 1000
0.31 1.3

SMAD6
0.4
0.2
0
-1000 0 1000
0.021 0.72

ENSGALG00000011747
0.6
0.3
0
-1000 0 1000
0.072 0.82

SREK1IP1
0.8
0.4
0
-1000 0 1000
0.15 1.4

FNBP1L
0.6
0.3
0
-1000 0 1000
0.24 1.1

ENSGALG00000013765
0.5
0.25
0
-1000 0 1000
0.092 0.84

REEP1
0.3
0.15
0
-1000 0 1000
0.00027 0.44

RALGPS2
0.4
0.2
0
-1000 0 1000
0.053 0.74

DYNC1I1
0.3
0.15
0
-1000 0 1000
0.00095 0.64

SMARCA5
1.2
0.6
0
-1000 0 1000
0.76 1.7

ENSGALG00000027571
0.6
0.3
0
-1000 0 1000
0.043 0.82

LAMTOR5
0.8
0.4
0
-1000 0 1000
0.17 1.1

SLC4A7
0.5
0.25
0
-1000 0 1000
0.058 0.71

SFPQ
1.6
0.8
0
-1000 0 1000
0.97 1.8

GPATCH11
0.5
0.25
0
-1000 0 1000
0.17 0.9

RCN2
0.8
0.4
0
-1000 0 1000
0.47 1.1

RRP1B
0.8
0.4
0
-1000 0 1000
0.28 1.2

NARS
0.8
0.4
0
-1000 0 1000
0.26 1.1

RPS16
3
1.5
0
-1000 0 1000
2.9 3.5

DICER1
0.4
0.2
0
-1000 0 1000
0.0053 0.66

ND4L
0.8
0.4
0
-1000 0 1000
0.38 1.4

TXN
1.6
0.8
0
-1000 0 1000
1.6 2.4

LDHA
0.3
0.15
0
-1000 0 1000
0.0034 0.42

PTPMT1
0.6
0.3
0
-1000 0 1000
0.27 1.1

KPNA3
0.5
0.25
0
-1000 0 1000
0.1 0.9

BMP2
0.2
0.1
0
-1000 0 1000
0.00023 0.71

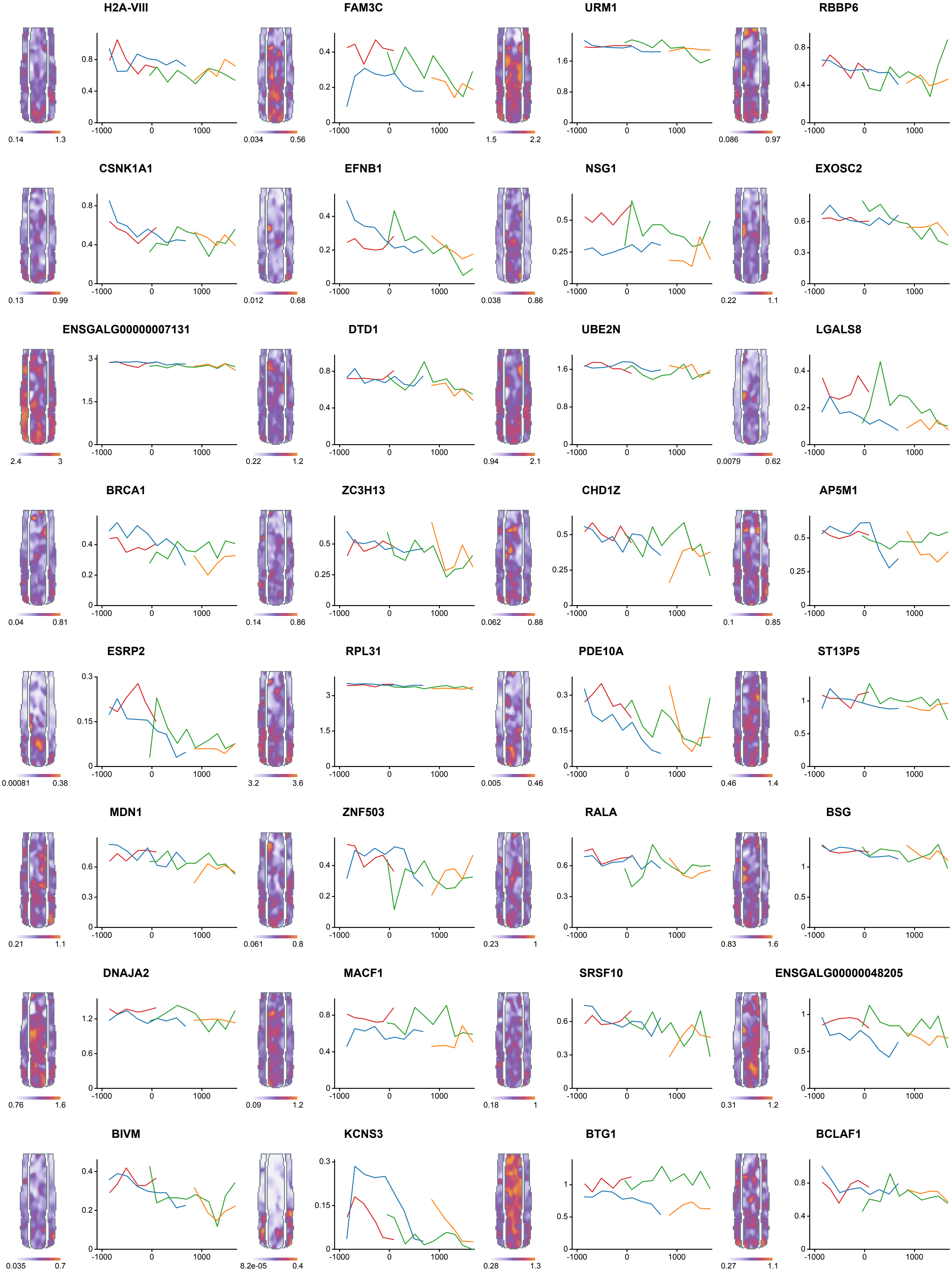

H2A-VIII
0.8 0.4 0
-1000 0 1000
0.14 1.3
FAM3C
0.4 0.2 0
-1000 0 1000
0.034 0.56
URM1
1.6 0.8 0
-1000 0 1000
1.5 2.2
RBBP6
0.8 0.4 0
-1000 0 1000
0.086 0.97
CSNK1A1
0.8 0.4 0
-1000 0 1000
0.13 0.99
EFNB1
0.4 0.2 0
-1000 0 1000
0.012 0.68
NSG1
0.5 0.25 0
-1000 0 1000
0.038 0.86
EXOSC2
0.6 0.3 0
-1000 0 1000
0.22 1.1
ENSGALG00000007131
3 1.5 0
-1000 0 1000
2.4 3
DTD1
0.8 0.4 0
-1000 0 1000
0.22 1.2
UBE2N
1.6 0.8 0
-1000 0 1000
0.94 2.1
LGALS8
0.4 0.2 0
-1000 0 1000
0.0079 0.62
BRCA1
0.4 0.2 0
-1000 0 1000
0.04 0.81
ZC3H13
0.5 0.25 0
-1000 0 1000
0.14 0.86
CHD1Z
0.5 0.25 0
-1000 0 1000
0.062 0.88
AP5M1
0.5 0.25 0
-1000 0 1000
0.1 0.85
ESRP2
0.3 0.15 0
-1000 0 1000
0.00081 0.38
RPL31
3 1.5 0
-1000 0 1000
3.2 3.6
PDE10A
0.3 0.15 0
-1000 0 1000
0.005 0.46
ST13P5
1 0.5 0
-1000 0 1000
0.46 1.4
MDN1
0.6 0.3 0
-1000 0 1000
0.21 1.1
ZNF503
0.4 0.2 0
-1000 0 1000
0.061 0.8
RALA
0.6 0.3 0
-1000 0 1000
0.23 1
BSG
1 0.5 0
-1000 0 1000
0.83 1.6
DNAJA2
1.2 0.6 0
-1000 0 1000
0.76 1.6
MACF1
0.8 0.4 0
-1000 0 1000
0.09 1.2
SRSF10
0.6 0.3 0
-1000 0 1000
0.18 1
ENSGALG00000048205
1 0.5 0
-1000 0 1000
0.31 1.2
BIVM
0.4 0.2 0
-1000 0 1000
0.035 0.7
KCNS3
0.3 0.15 0
-1000 0 1000
8.2e-05 0.4
BTG1
1 0.5 0
-1000 0 1000
0.28 1.3
BCLAF1
0.8 0.4 0
-1000 0 1000
0.27 1.1

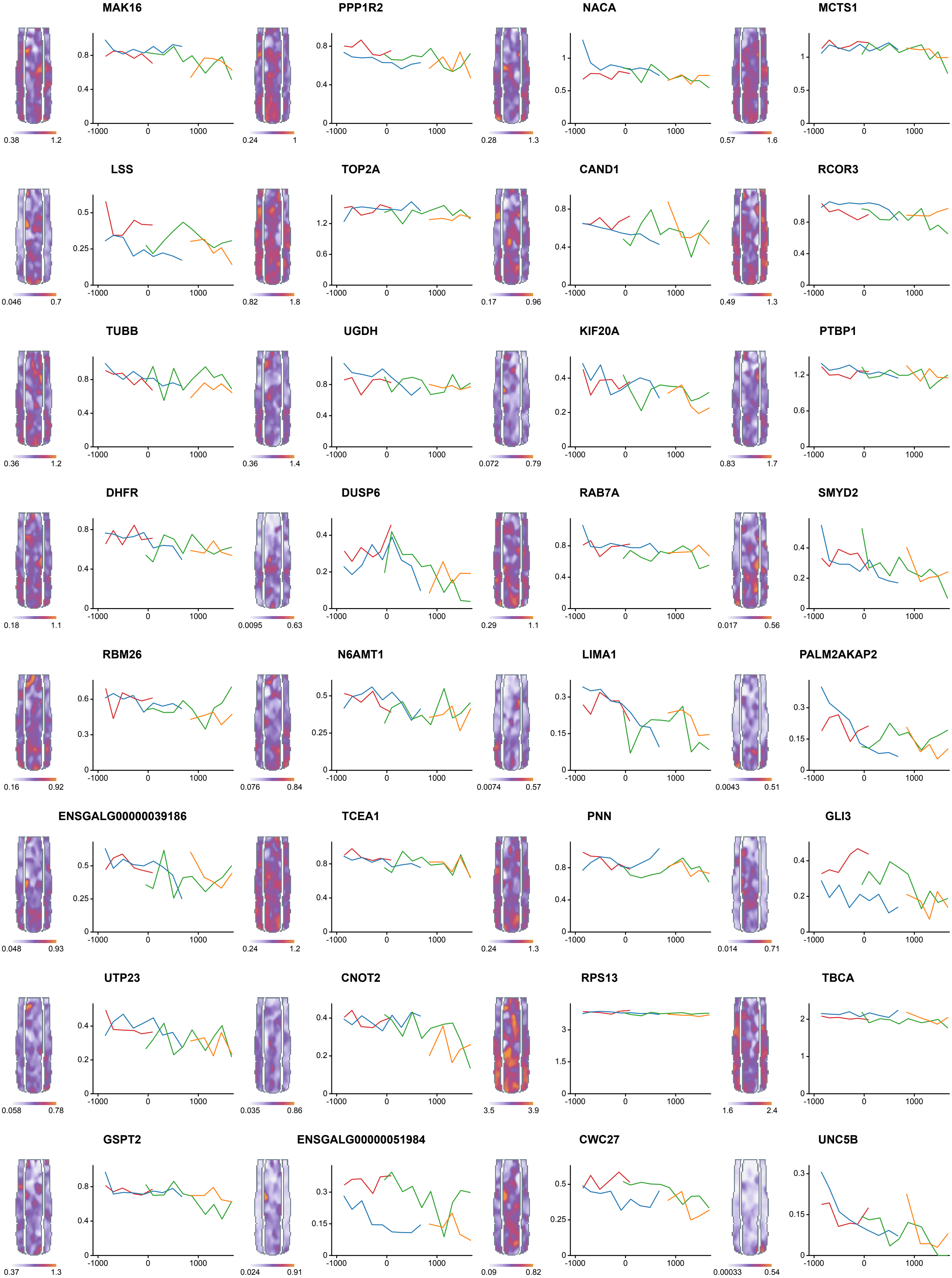

MAK16
0.38 1.2
0 0.4 0.8
-1000 0 1000
PPP1R2
0.24 1
0 0.4 0.8
-1000 0 1000
NACA
0.28 1.3
0 0.5 1
-1000 0 1000
MCTS1
0.57 1.6
0 0.5 1
-1000 0 1000
LSS
0.046 0.7
0 0.25 0.5
-1000 0 1000
TOP2A
0.82 1.8
0 0.6 1.2
-1000 0 1000
CAND1
0.17 0.96
0 0.4 0.8
-1000 0 1000
RCOR3
0.49 1.3
0 0.4 0.8
-1000 0 1000
TUBB
0.36 1.2
0 0.4 0.8
-1000 0 1000
UGDH
0.36 1.4
0 0.4 0.8
-1000 0 1000
KIF20A
0.072 0.79
0 0.2 0.4
-1000 0 1000
PTBP1
0.83 1.7
0 0.6 1.2
-1000 0 1000
DHFR
0.18 1.1
0 0.4 0.8
-1000 0 1000
DUSP6
0.0095 0.63
0 0.2 0.4
-1000 0 1000
RAB7A
0.29 1.1
0 0.4 0.8
-1000 0 1000
SMYD2
0.017 0.56
0 0.2 0.4
-1000 0 1000
RBM26
0.16 0.92
0 0.3 0.6
-1000 0 1000
N6AMT1
0.076 0.84
0 0.25 0.5
-1000 0 1000
LIMA1
0.0074 0.57
0 0.15 0.3
-1000 0 1000
PALM2AKAP2
0.0043 0.51
0 0.15 0.3
-1000 0 1000
ENSGALG00000039186
0.048 0.93
0 0.25 0.5
-1000 0 1000
TCEA1
0.24 1.2
0 0.4 0.8
-1000 0 1000
PNN
0.24 1.3
0 0.4 0.8
-1000 0 1000
GLI3
0.014 0.71
0 0.2 0.4
-1000 0 1000
UTP23
0.058 0.78
0 0.2 0.4
-1000 0 1000
CNOT2
0.035 0.86
0 0.2 0.4
-1000 0 1000
RPS13
3.5 3.9
0 1.5 3
-1000 0 1000
TBCA
1.6 2.4
0 1 2
-1000 0 1000
GSPT2
0.37 1.3
0 0.4 0.8
-1000 0 1000
ENSGALG00000051984
0.024 0.91
0 0.15 0.3
-1000 0 1000
CWC27
0.09 0.82
0 0.25 0.5
-1000 0 1000
UNC5B
0.00033 0.54
0 0.15 0.3
-1000 0 1000

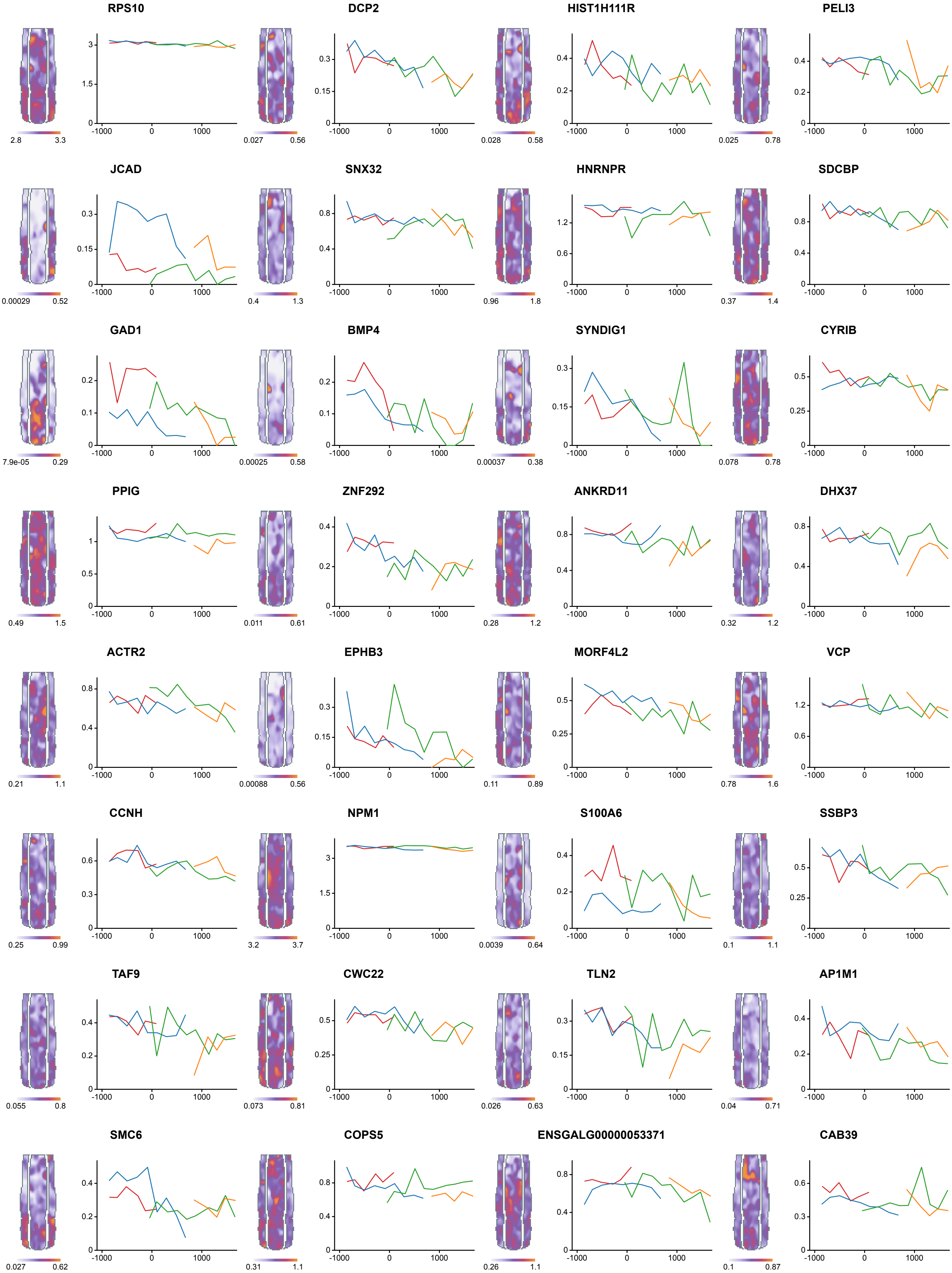

RPS10
3 1.5 0
-1000 0 1000
2.8 3.3
DCP2
0.3 0.15 0
-1000 0 1000
0.027 0.56
HIST1H111R
0.4 0.2 0
-1000 0 1000
0.028 0.58
PELI3
0.4 0.2 0
-1000 0 1000
0.025 0.78
JCAD
0.3 0.15 0
-1000 0 1000
0.00029 0.52
SNX32
0.8 0.4 0
-1000 0 1000
0.4 1.3
HNRNPR
1.2 0.6 0
-1000 0 1000
0.96 1.8
SDCBP
0.8 0.4 0
-1000 0 1000
0.37 1.4
GAD1
0.2 0.1 0
-1000 0 1000
7.9e-05 0.29
BMP4
0.2 0.1 0
-1000 0 1000
0.00025 0.58
SYNDIG1
0.3 0.15 0
-1000 0 1000
0.00037 0.38
CYRIB
0.5 0.25 0
-1000 0 1000
0.078 0.78
PPIG
1 0.5 0
-1000 0 1000
0.49 1.5
ZNF292
0.4 0.2 0
-1000 0 1000
0.011 0.61
ANKRD11
0.8 0.4 0
-1000 0 1000
0.28 1.2
DHX37
0.8 0.4 0
-1000 0 1000
0.32 1.2
ACTR2
0.8 0.4 0
-1000 0 1000
0.21 1.1
EPHB3
0.3 0.15 0
-1000 0 1000
0.00088 0.56
MORF4L2
0.5 0.25 0
-1000 0 1000
0.11 0.89
VCP
1.2 0.6 0
-1000 0 1000
0.78 1.6
CCNH
0.6 0.3 0
-1000 0 1000
0.25 0.99
NPM1
3 1.5 0
-1000 0 1000
3.2 3.7
S100A6
0.4 0.2 0
-1000 0 1000
0.0039 0.64
SSBP3
0.5 0.25 0
-1000 0 1000
0.1 1.1
TAF9
0.4 0.2 0
-1000 0 1000
0.055 0.8
CWC22
0.5 0.25 0
-1000 0 1000
0.073 0.81
TLN2
0.3 0.15 0
-1000 0 1000
0.026 0.63
AP1M1
0.4 0.2 0
-1000 0 1000
0.04 0.71
SMC6
0.4 0.2 0
-1000 0 1000
0.027 0.62
COPS5
0.8 0.4 0
-1000 0 1000
0.31 1.1
ENSGALG00000053371
0.8 0.4 0
-1000 0 1000
0.26 1.1
CAB39
0.6 0.3 0
-1000 0 1000
0.1 0.87

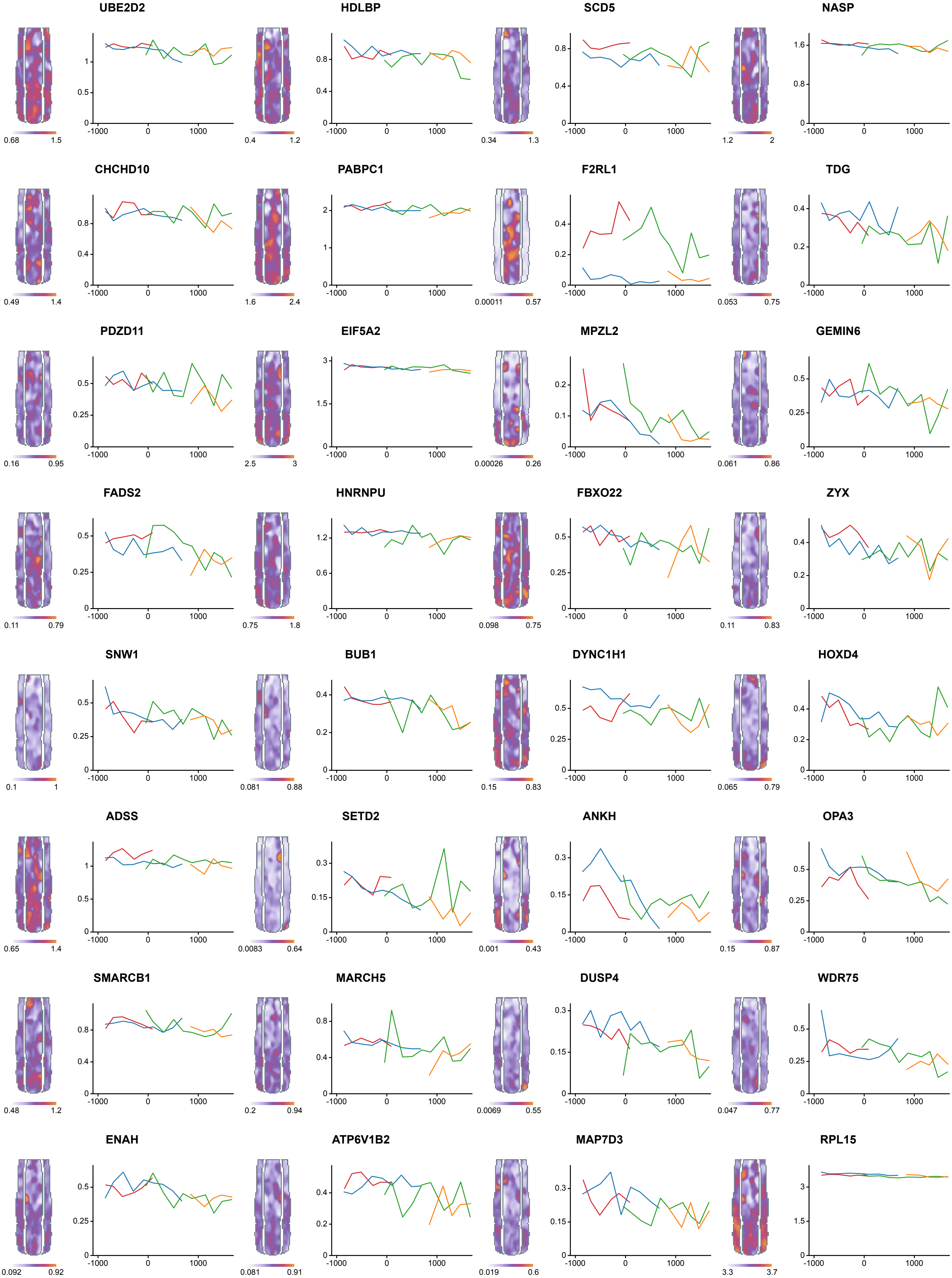

UBE2D2
0, 0.5, 1
-1000, 0, 1000
0.68 1.5
HDLBP
0, 0.4, 0.8
-1000, 0, 1000
0.4 1.2
SCD5
0, 0.4, 0.8
-1000, 0, 1000
0.34 1.3
NASP
0, 0.8, 1.6
-1000, 0, 1000
1.2 2
CHCHD10
0, 0.4, 0.8
-1000, 0, 1000
0.49 1.4
PABPC1
0, 1, 2
-1000, 0, 1000
1.6 2.4
F2RL1
0, 0.2, 0.4
-1000, 0, 1000
0.00011 0.57
TDG
0, 0.2, 0.4
-1000, 0, 1000
0.053 0.75
PDZD11
0, 0.25, 0.5
-1000, 0, 1000
0.16 0.95
EIF5A2
0, 1.5, 3
-1000, 0, 1000
2.5 3
MPZL2
0, 0.1, 0.2
-1000, 0, 1000
0.00026 0.26
GEMIN6
0, 0.25, 0.5
-1000, 0, 1000
0.061 0.86
FADS2
0, 0.25, 0.5
-1000, 0, 1000
0.11 0.79
HNRNPU
0, 0.6, 1.2
-1000, 0, 1000
0.75 1.8
FBXO22
0, 0.25, 0.5
-1000, 0, 1000
0.098 0.75
ZYX
0, 0.2, 0.4
-1000, 0, 1000
0.11 0.83
SNW1
0, 0.25, 0.5
-1000, 0, 1000
0.1 1
BUB1
0, 0.2, 0.4
-1000, 0, 1000
0.081 0.88
DYNC1H1
0, 0.25, 0.5
-1000, 0, 1000
0.15 0.83
HOXD4
0, 0.2, 0.4
-1000, 0, 1000
0.065 0.79
ADSS
0, 0.5, 1
-1000, 0, 1000
0.65 1.4
SETD2
0, 0.15, 0.3
-1000, 0, 1000
0.0083 0.64
ANKH
0, 0.15, 0.3
-1000, 0, 1000
0.001 0.43
OPA3
0, 0.25, 0.5
-1000, 0, 1000
0.15 0.87
SMARCB1
0, 0.4, 0.8
-1000, 0, 1000
0.48 1.2
MARCH5
0, 0.4, 0.8
-1000, 0, 1000
0.2 0.94
DUSP4
0, 0.15, 0.3
-1000, 0, 1000
0.0069 0.55
WDR75
0, 0.25, 0.5
-1000, 0, 1000
0.047 0.77
ENAH
0, 0.25, 0.5
-1000, 0, 1000
0.092 0.92
ATP6V1B2
0, 0.2, 0.4
-1000, 0, 1000
0.081 0.91
MAP7D3
0, 0.15, 0.3
-1000, 0, 1000
0.019 0.6
RPL15
0, 1.5, 3
-1000, 0, 1000
3.3 3.7

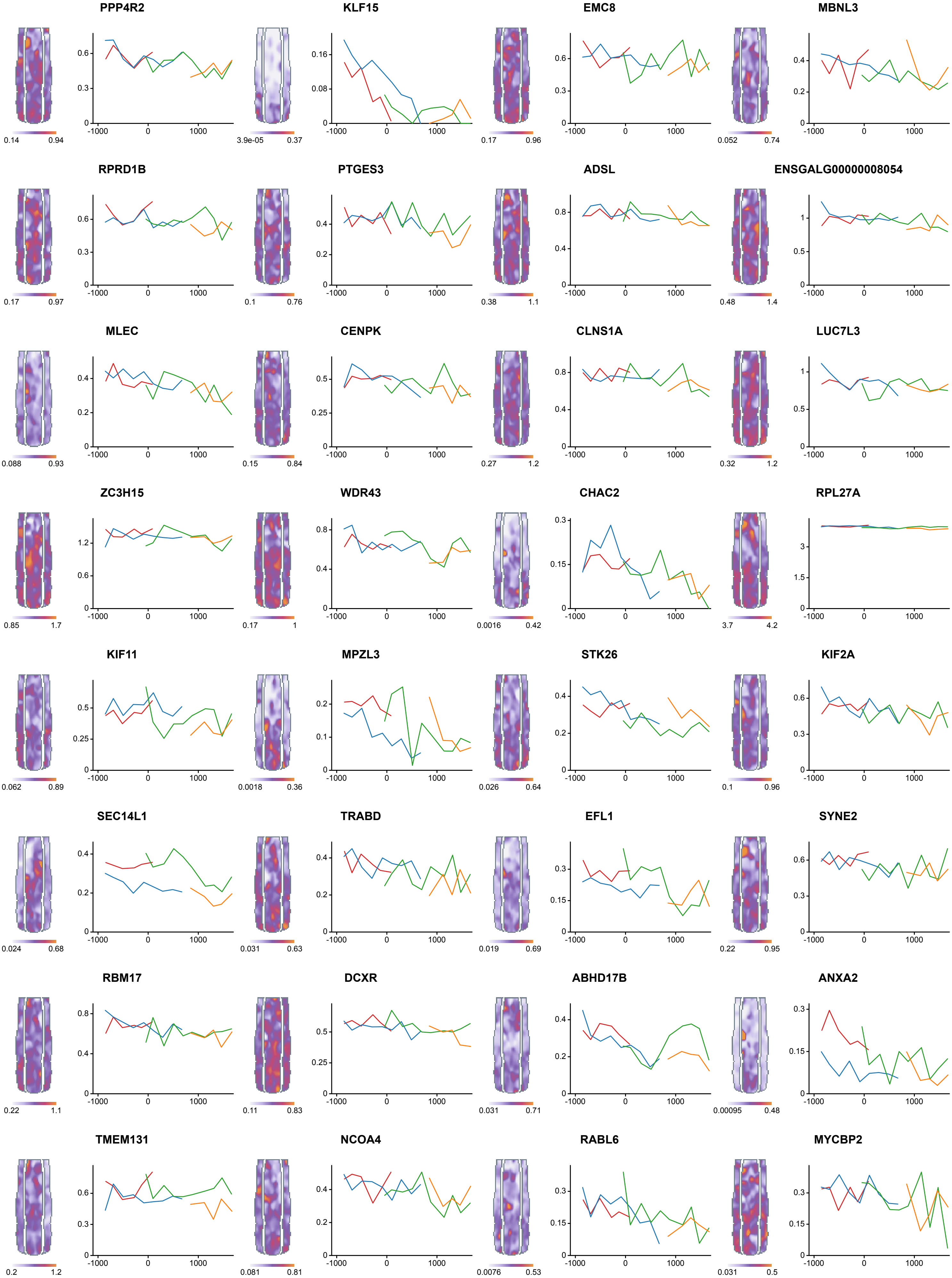


PPP4R2
0 0.3 0.6
-1000 0 1000
0.14 0.94
KLF15
0 0.08 0.16
-1000 0 1000
3.9e-05 0.37
EMC8
0 0.3 0.6
-1000 0 1000
0.17 0.96
MBNL3
0 0.2 0.4
-1000 0 1000
0.052 0.74
RPRD1B
0 0.3 0.6
-1000 0 1000
0.17 0.97
PTGES3
0 0.2 0.4
-1000 0 1000
0.1 0.76
ADSL
0 0.4 0.8
-1000 0 1000
0.38 1.1
ENSGALG00000008054
0 0.5 1
-1000 0 1000
0.48 1.4
MLEC
0 0.2 0.4
-1000 0 1000
0.088 0.93
CENPK
0 0.25 0.5
-1000 0 1000
0.15 0.84
CLNS1A
0 0.4 0.8
-1000 0 1000
0.27 1.2
LUC7L3
0 0.5 1
-1000 0 1000
0.32 1.2
ZC3H15
0 0.6 1.2
-1000 0 1000
0.85 1.7
WDR43
0 0.4 0.8
-1000 0 1000
0.17 1
CHAC2
0 0.15 0.3
-1000 0 1000
0.0016 0.42
RPL27A
0 1.5 3
-1000 0 1000
3.7 4.2
KIF11
0 0.25 0.5
-1000 0 1000
0.062 0.89
MPZL3
0 0.1 0.2
-1000 0 1000
0.0018 0.36
STK26
0 0.2 0.4
-1000 0 1000
0.026 0.64
KIF2A
0 0.3 0.6
-1000 0 1000
0.1 0.96
SEC14L1
0 0.2 0.4
-1000 0 1000
0.024 0.68
TRABD
0 0.2 0.4
-1000 0 1000
0.031 0.63
EFL1
0 0.15 0.3
-1000 0 1000
0.019 0.69
SYNE2
0 0.3 0.6
-1000 0 1000
0.22 0.95
RBM17
0 0.4 0.8
-1000 0 1000
0.22 1.1
DCXR
0 0.25 0.5
-1000 0 1000
0.11 0.83
ABHD17B
0 0.2 0.4
-1000 0 1000
0.031 0.71
ANXA2
0 0.15 0.3
-1000 0 1000
0.00095 0.48
TMEM131
0 0.3 0.6
-1000 0 1000
0.2 1.2
NCOA4
0 0.2 0.4
-1000 0 1000
0.081 0.81
RABL6
0 0.15 0.3
-1000 0 1000
0.0076 0.53
MYCBP2
0 0.15 0.3
-1000 0 1000
0.031 0.5

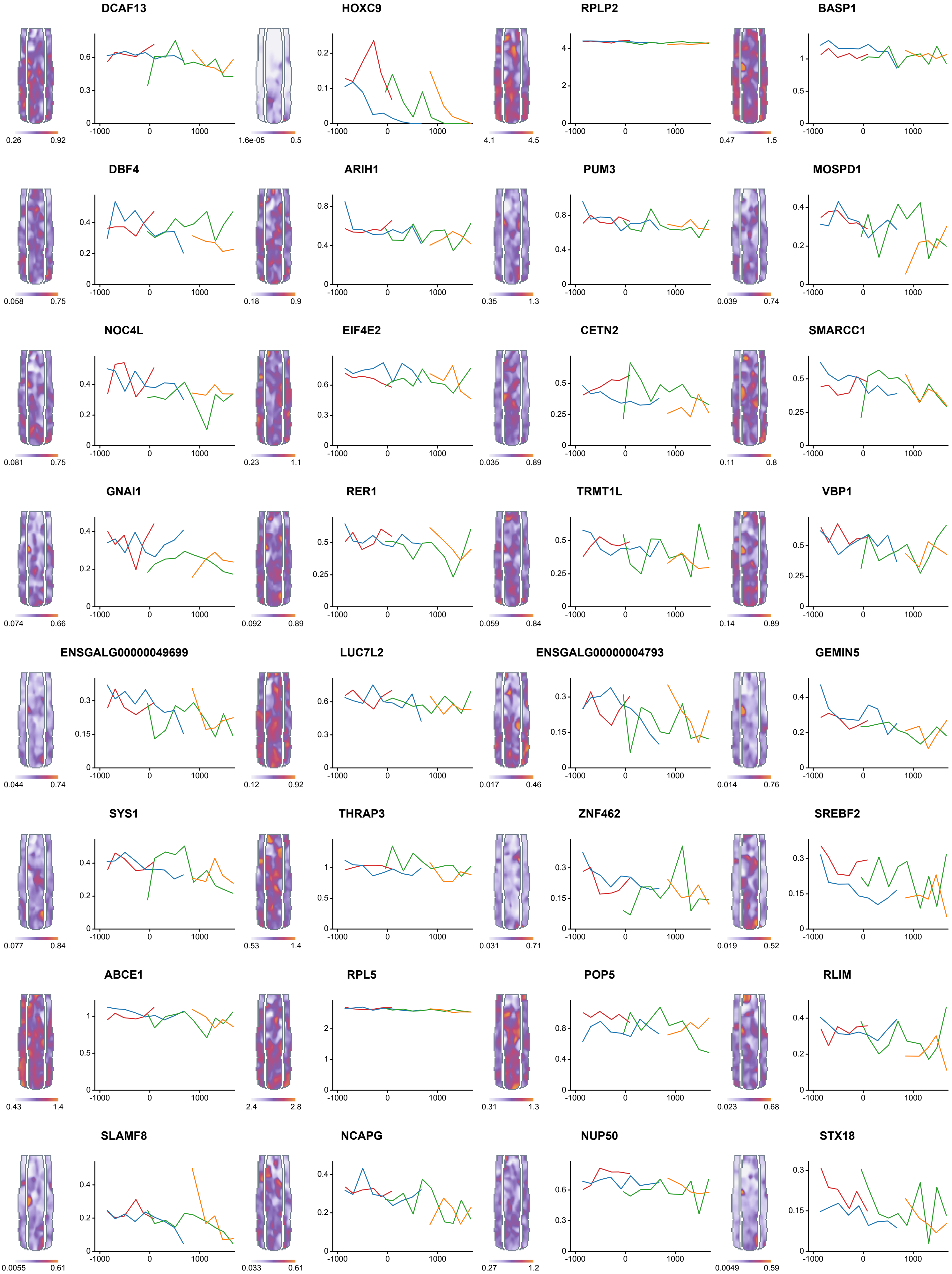

DCAF13
0.6 0.3 0
-1000 0 1000
0.26 0.92
HOXC9
0.2 0.1 0
-1000 0 1000
1.6e-05 0.5
RPLP2
4 2 0
-1000 0 1000
4.1 4.5
BASP1
1 0.5 0
-1000 0 1000
0.47 1.5
DBF4
0.4 0.2 0
-1000 0 1000
0.058 0.75
ARIH1
0.8 0.4 0
-1000 0 1000
0.18 0.9
PUM3
0.8 0.4 0
-1000 0 1000
0.35 1.3
MOSPD1
0.4 0.2 0
-1000 0 1000
0.039 0.74
NOC4L
0.4 0.2 0
-1000 0 1000
0.081 0.75
EIF4E2
0.6 0.3 0
-1000 0 1000
0.23 1.1
CETN2
0.5 0.25 0
-1000 0 1000
0.035 0.89
SMARCC1
0.5 0.25 0
-1000 0 1000
0.11 0.8
GNAI1
0.4 0.2 0
-1000 0 1000
0.074 0.66
RER1
0.5 0.25 0
-1000 0 1000
0.092 0.89
TRMT1L
0.5 0.25 0
-1000 0 1000
0.059 0.84
VBP1
0.5 0.25 0
-1000 0 1000
0.14 0.89
ENSGALG00000049699
0.3 0.15 0
-1000 0 1000
0.044 0.74
LUC7L2
0.6 0.3 0
-1000 0 1000
0.12 0.92
ENSGALG00000004793
0.3 0.15 0
-1000 0 1000
0.017 0.46
GEMIN5
0.4 0.2 0
-1000 0 1000
0.014 0.76
SYS1
0.4 0.2 0
-1000 0 1000
0.077 0.84
THRAP3
1 0.5 0
-1000 0 1000
0.53 1.4
ZNF462
0.3 0.15 0
-1000 0 1000
0.031 0.71
SREBF2
0.3 0.15 0
-1000 0 1000
0.019 0.52
ABCE1
1 0.5 0
-1000 0 1000
0.43 1.4
RPL5
2 1 0
-1000 0 1000
2.4 2.8
POP5
0.8 0.4 0
-1000 0 1000
0.31 1.3
RLIM
0.4 0.2 0
-1000 0 1000
0.023 0.68
SLAMF8
0.4 0.2 0
-1000 0 1000
0.0055 0.61
NCAPG
0.4 0.2 0
-1000 0 1000
0.033 0.61
NUP50
0.6 0.3 0
-1000 0 1000
0.27 1.2
STX18
0.3 0.15 0
-1000 0 1000
0.0049 0.59

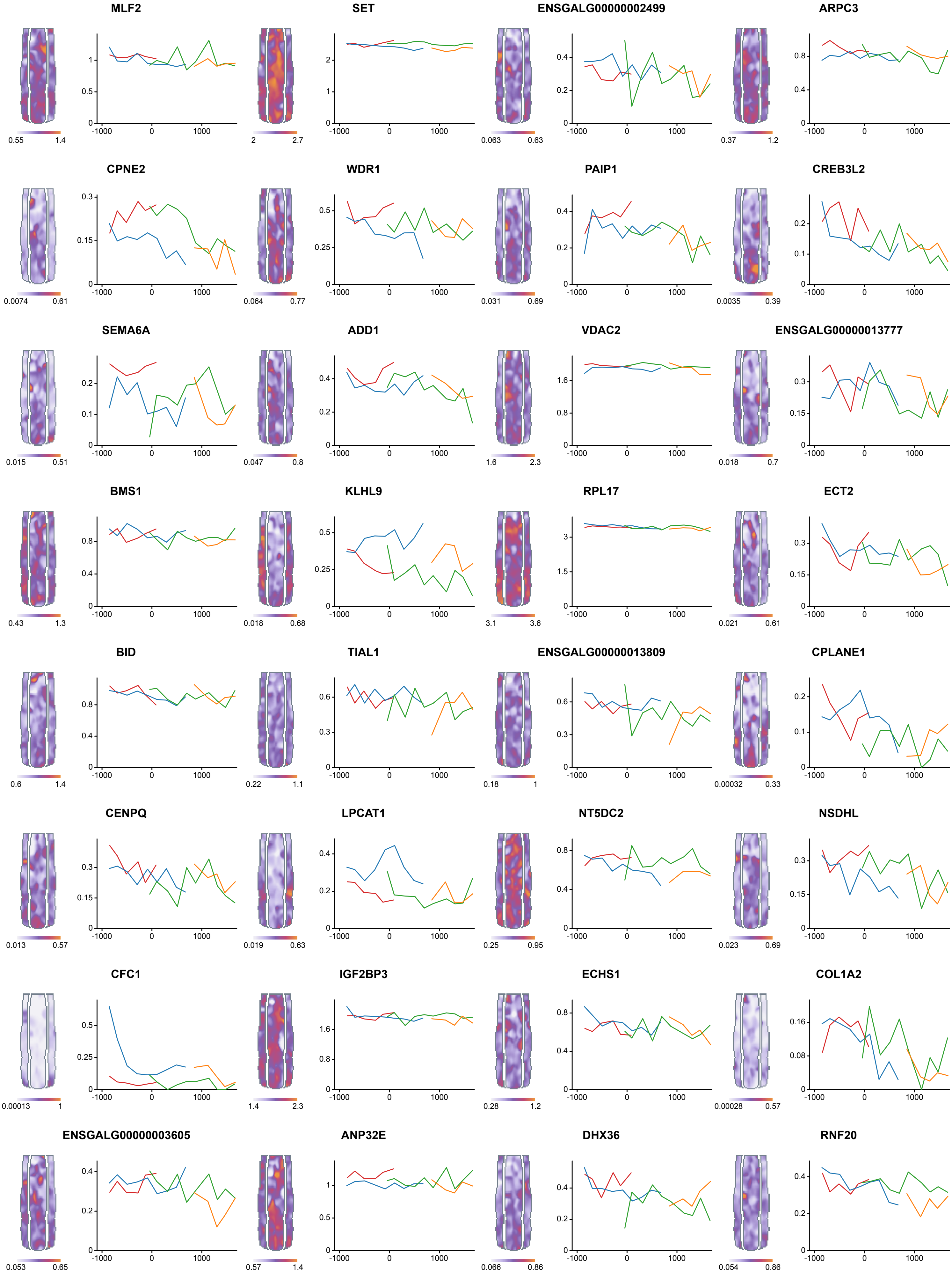

MLF2
0.55 1.4
1 0.5 0
-1000 0 1000
SET
2 2.7
2 1 0
-1000 0 1000
ENSGALG00000002499
0.063 0.63
0.4 0.2 0
-1000 0 1000
ARPC3
0.37 1.2
0.8 0.4 0
-1000 0 1000
CPNE2
0.0074 0.61
0.3 0.15 0
-1000 0 1000
WDR1
0.064 0.77
0.5 0.25 0
-1000 0 1000
PAIP1
0.031 0.69
0.4 0.2 0
-1000 0 1000
CREB3L2
0.0035 0.39
0.2 0.1 0
-1000 0 1000
SEMA6A
0.015 0.51
0.2 0.1 0
-1000 0 1000
ADD1
0.047 0.8
0.4 0.2 0
-1000 0 1000
VDAC2
1.6 2.3
1.6 0.8 0
-1000 0 1000
ENSGALG00000013777
0.018 0.7
0.3 0.15 0
-1000 0 1000
BMS1
0.43 1.3
0.8 0.4 0
-1000 0 1000
KLHL9
0.018 0.68
0.5 0.25 0
-1000 0 1000
RPL17
3.1 3.6
3 1.5 0
-1000 0 1000
ECT2
0.021 0.61
0.3 0.15 0
-1000 0 1000
BID
0.6 1.4
0.8 0.4 0
-1000 0 1000
TIAL1
0.22 1.1
0.6 0.3 0
-1000 0 1000
ENSGALG00000013809
0.18 1
0.6 0.3 0
-1000 0 1000
CPLANE1
0.00032 0.33
0.2 0.1 0
-1000 0 1000
CENPQ
0.013 0.57
0.3 0.15 0
-1000 0 1000
LPCAT1
0.019 0.63
0.4 0.2 0
-1000 0 1000
NT5DC2
0.25 0.95
0.8 0.4 0
-1000 0 1000
NSDHL
0.023 0.69
0.3 0.15 0
-1000 0 1000
CFC1
0.00013 1
0.5 0.25 0
-1000 0 1000
IGF2BP3
1.4 2.3
1.6 0.8 0
-1000 0 1000
ECHS1
0.28 1.2
0.8 0.4 0
-1000 0 1000
COL1A2
0.00028 0.57
0.16 0.08 0
-1000 0 1000
ENSGALG00000003605
0.053 0.65
0.4 0.2 0
-1000 0 1000
ANP32E
0.57 1.4
1 0.5 0
-1000 0 1000
DHX36
0.066 0.86
0.4 0.2 0
-1000 0 1000
RNF20
0.054 0.86
0.4 0.2 0
-1000 0 1000

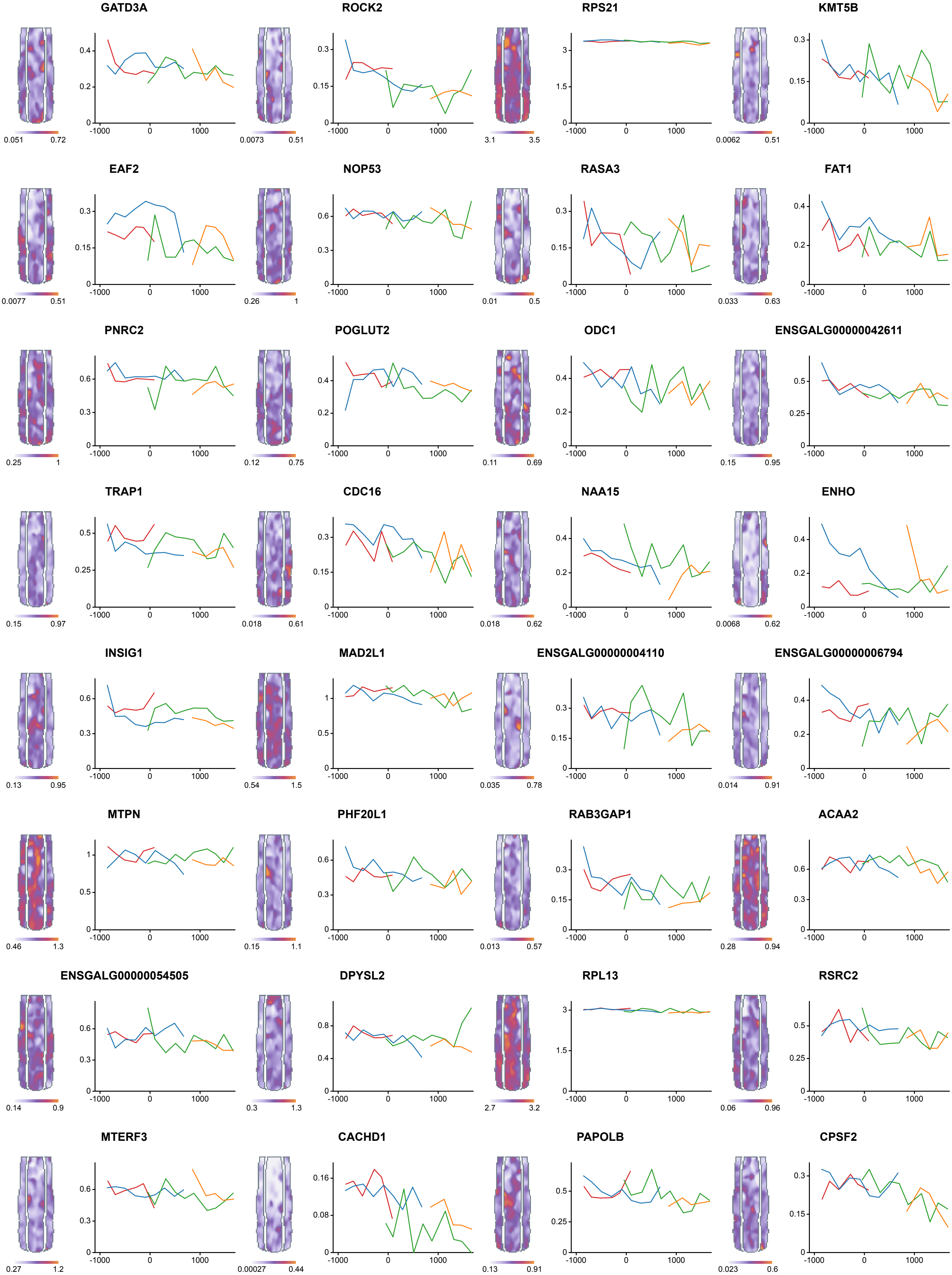

GATD3A
0.4 0.2 0
-1000 0 1000
0.051 0.72
ROCK2
0.3 0.15 0
-1000 0 1000
0.0073 0.51
RPS21
3 1.5 0
-1000 0 1000
3.1 3.5
KMT5B
0.3 0.15 0
-1000 0 1000
0.0062 0.51
EAF2
0.3 0.15 0
-1000 0 1000
0.0077 0.51
NOP53
0.6 0.3 0
-1000 0 1000
0.26 1
RASA3
0.3 0.15 0
-1000 0 1000
0.01 0.5
FAT1
0.4 0.2 0
-1000 0 1000
0.033 0.63
PNRC2
0.6 0.3 0
-1000 0 1000
0.25 1
POGLUT2
0.4 0.2 0
-1000 0 1000
0.12 0.75
ODC1
0.4 0.2 0
-1000 0 1000
0.11 0.69
ENSGALG00000042611
0.5 0.25 0
-1000 0 1000
0.15 0.95
TRAP1
0.5 0.25 0
-1000 0 1000
0.15 0.97
CDC16
0.3 0.15 0
-1000 0 1000
0.018 0.61
NAA15
0.4 0.2 0
-1000 0 1000
0.018 0.62
ENHO
0.4 0.2 0
-1000 0 1000
0.0068 0.62
INSIG1
0.6 0.3 0
-1000 0 1000
0.13 0.95
MAD2L1
1 0.5 0
-1000 0 1000
0.54 1.5
ENSGALG00000004110
0.3 0.15 0
-1000 0 1000
0.035 0.78
ENSGALG00000006794
0.4 0.2 0
-1000 0 1000
0.014 0.91
MTPN
1 0.5 0
-1000 0 1000
0.46 1.3
PHF20L1
0.6 0.3 0
-1000 0 1000
0.15 1.1
RAB3GAP1
0.3 0.15 0
-1000 0 1000
0.013 0.57
ACAA2
0.6 0.3 0
-1000 0 1000
0.28 0.94
ENSGALG00000054505
0.6 0.3 0
-1000 0 1000
0.14 0.9
DPYSL2
0.8 0.4 0
-1000 0 1000
0.3 1.3
RPL13
3 1.5 0
-1000 0 1000
2.7 3.2
RSRC2
0.5 0.25 0
-1000 0 1000
0.06 0.96
MTERF3
0.6 0.3 0
-1000 0 1000
0.27 1.2
CACHD1
0.16 0.08 0
-1000 0 1000
0.00027 0.44
PAPOLB
0.5 0.25 0
-1000 0 1000
0.13 0.91
CPSF2
0.3 0.15 0
-1000 0 1000
0.023 0.6

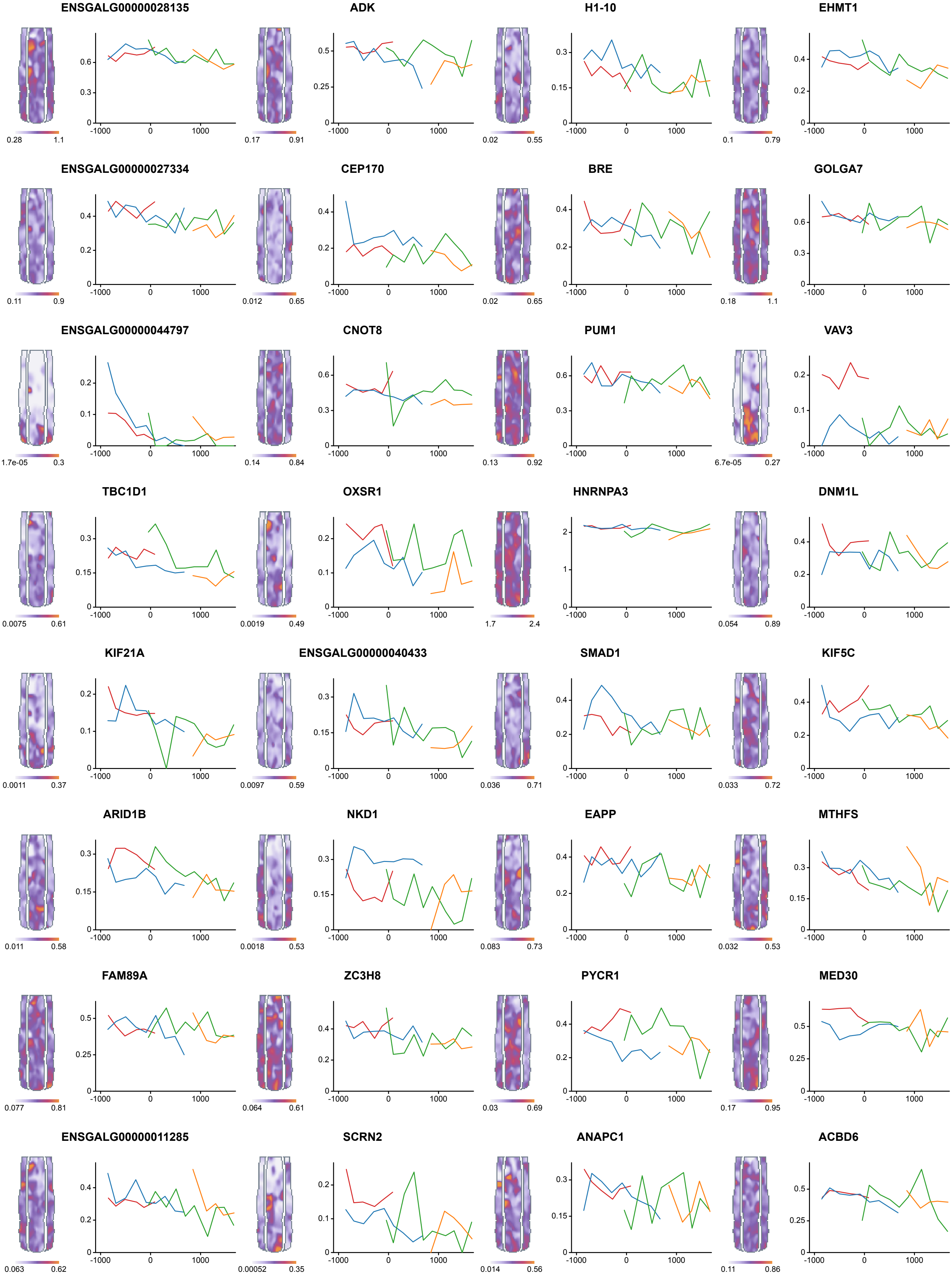

ENSGALG00000028135
0.6 0.3 0
-1000 0 1000
0.28 1.1
ADK
0.5 0.25 0
-1000 0 1000
0.17 0.91
H1-10
0.3 0.15 0
-1000 0 1000
0.02 0.55
EHMT1
0.4 0.2 0
-1000 0 1000
0.1 0.79
ENSGALG00000027334
0.4 0.2 0
-1000 0 1000
0.11 0.9
CEP170
0.4 0.2 0
-1000 0 1000
0.012 0.65
BRE
0.4 0.2 0
-1000 0 1000
0.02 0.65
GOLGA7
0.6 0.3 0
-1000 0 1000
0.18 1.1
ENSGALG00000044797
0.2 0.1 0
-1000 0 1000
1.7e-05 0.3
CNOT8
0.6 0.3 0
-1000 0 1000
0.14 0.84
PUM1
0.6 0.3 0
-1000 0 1000
0.13 0.92
VAV3
0.2 0.1 0
-1000 0 1000
6.7e-05 0.27
TBC1D1
0.3 0.15 0
-1000 0 1000
0.0075 0.61
OXSR1
0.2 0.1 0
-1000 0 1000
0.0019 0.49
HNRNPA3
2 1 0
-1000 0 1000
1.7 2.4
DNM1L
0.4 0.2 0
-1000 0 1000
0.054 0.89
KIF21A
0.2 0.1 0
-1000 0 1000
0.0011 0.37
ENSGALG00000040433
0.3 0.15 0
-1000 0 1000
0.0097 0.59
SMAD1
0.4 0.2 0
-1000 0 1000
0.036 0.71
KIF5C
0.4 0.2 0
-1000 0 1000
0.033 0.72
ARID1B
0.3 0.15 0
-1000 0 1000
0.011 0.58
NKD1
0.3 0.15 0
-1000 0 1000
0.0018 0.53
EAPP
0.4 0.2 0
-1000 0 1000
0.083 0.73
MTHFS
0.3 0.15 0
-1000 0 1000
0.032 0.53
FAM89A
0.5 0.25 0
-1000 0 1000
0.077 0.81
ZC3H8
0.4 0.2 0
-1000 0 1000
0.064 0.61
PYCR1
0.4 0.2 0
-1000 0 1000
0.03 0.69
MED30
0.5 0.25 0
-1000 0 1000
0.17 0.95
ENSGALG00000011285
0.4 0.2 0
-1000 0 1000
0.063 0.62
SCRN2
0.2 0.1 0
-1000 0 1000
0.00052 0.35
ANAPC1
0.3 0.15 0
-1000 0 1000
0.014 0.56
ACBD6
0.5 0.25 0
-1000 0 1000
0.11 0.86

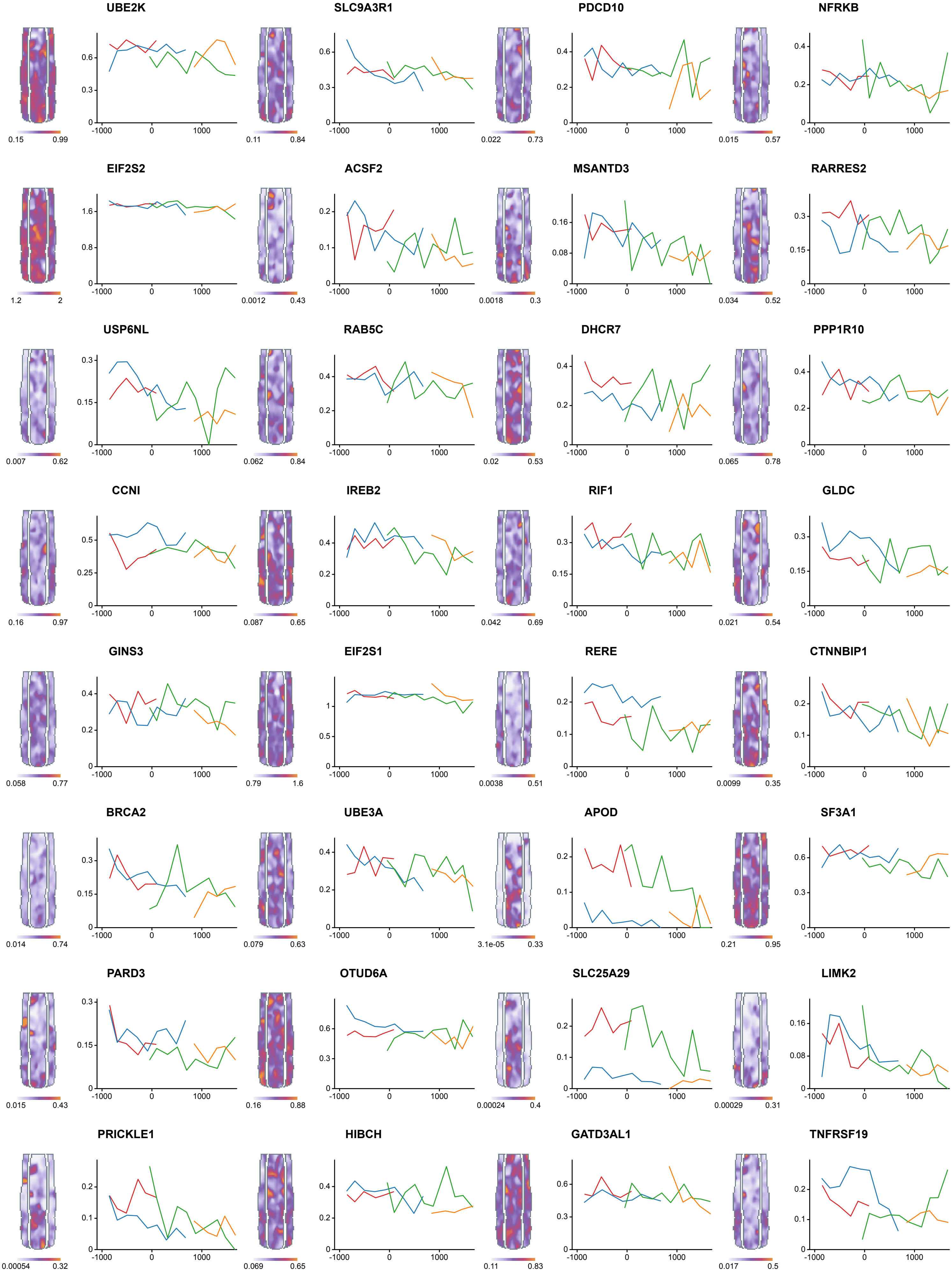

UBE2K
0.6
0.3
0
-1000 0 1000
0.15 0.99

SLC9A3R1
0.6
0.3
0
-1000 0 1000
0.11 0.84

PDCD10
0.4
0.2
0
-1000 0 1000
0.022 0.73

NFRKB
0.4
0.2
0
-1000 0 1000
0.015 0.57

EIF2S2
1.6
0.8
0
-1000 0 1000
1.2 2

ACSF2
0.2
0.1
0
-1000 0 1000
0.0012 0.43

MSANTD3
0.16
0.08
0
-1000 0 1000
0.0018 0.3

RARRES2
0.3
0.15
0
-1000 0 1000
0.034 0.52

USP6NL
0.3
0.15
0
-1000 0 1000
0.007 0.62

RAB5C
0.4
0.2
0
-1000 0 1000
0.062 0.84

DHCR7
0.4
0.2
0
-1000 0 1000
0.02 0.53

PPP1R10
0.4
0.2
0
-1000 0 1000
0.065 0.78

CCNI
0.5
0.25
0
-1000 0 1000
0.16 0.97

IREB2
0.4
0.2
0
-1000 0 1000
0.087 0.65

RIF1
0.3
0.15
0
-1000 0 1000
0.042 0.69

GLDC
0.3
0.15
0
-1000 0 1000
0.021 0.54

GINS3
0.4
0.2
0
-1000 0 1000
0.058 0.77

EIF2S1
1
0.5
0
-1000 0 1000
0.79 1.6

RERE
0.2
0.1
0
-1000 0 1000
0.0038 0.51

CTNNBIP1
0.2
0.1
0
-1000 0 1000
0.0099 0.35

BRCA2
0.3
0.15
0
-1000 0 1000
0.014 0.74

UBE3A
0.4
0.2
0
-1000 0 1000
0.079 0.63

APOD
0.2
0.1
0
-1000 0 1000
3.1e-05 0.33

SF3A1
0.6
0.3
0
-1000 0 1000
0.21 0.95

PARD3
0.3
0.15
0
-1000 0 1000
0.015 0.43

OTUD6A
0.6
0.3
0
-1000 0 1000
0.16 0.88

SLC25A29
0.2
0.1
0
-1000 0 1000
0.00024 0.4

LIMK2
0.16
0.08
0
-1000 0 1000
0.00029 0.31

PRICKLE1
0.2
0.1
0
-1000 0 1000
0.00054 0.32

HIBCH
0.4
0.2
0
-1000 0 1000
0.069 0.65

GATD3AL1
0.6
0.3
0
-1000 0 1000
0.11 0.83

TNFRSF19
0.2
0.1
0
-1000 0 1000
0.017 0.5

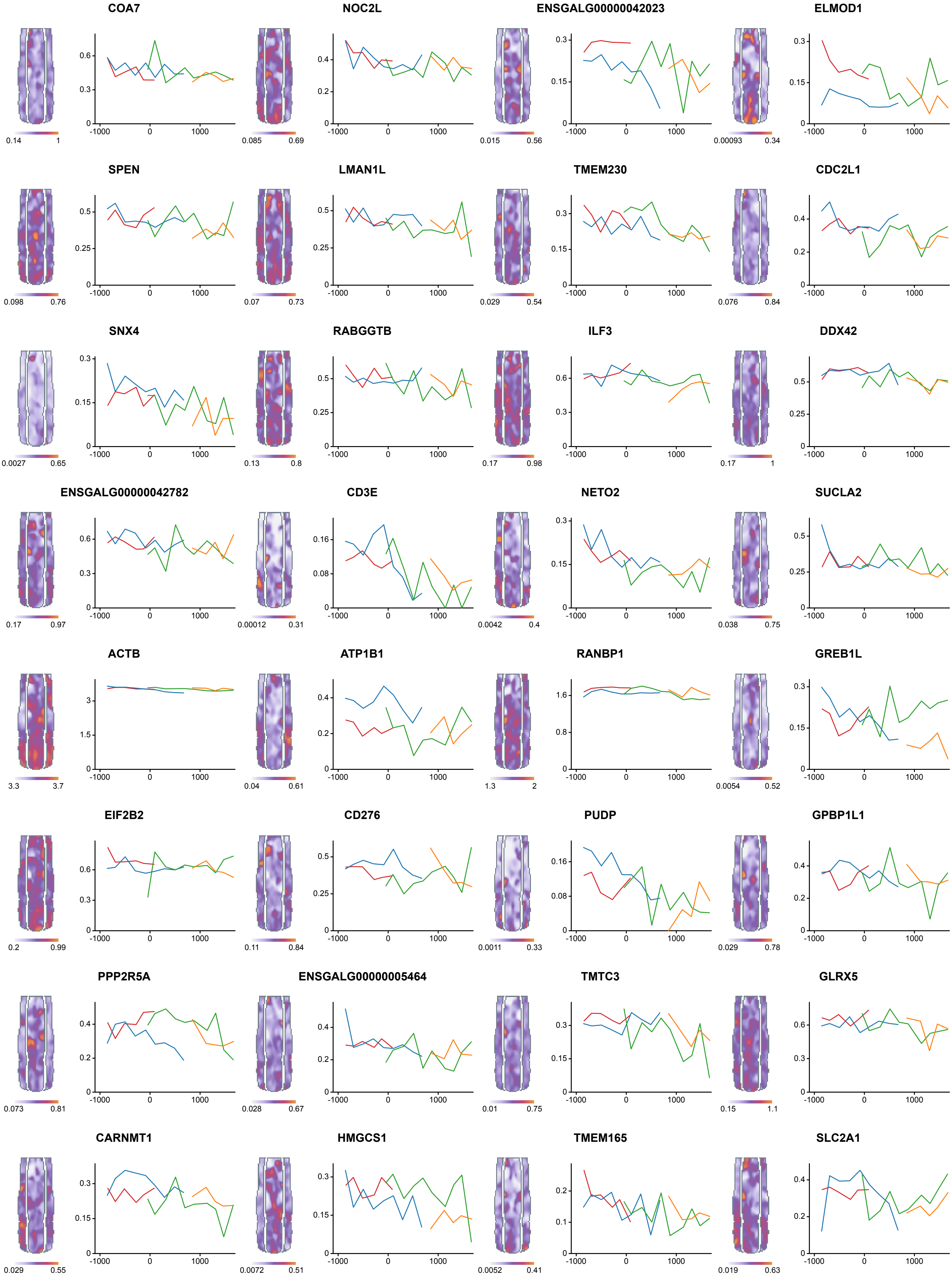

COA7
0.6 0.3 0
-1000 0 1000
0.14 1
NOC2L
0.4 0.2 0
-1000 0 1000
0.085 0.69
ENSGALG00000042023
0.3 0.15 0
-1000 0 1000
0.015 0.56
ELMOD1
0.3 0.15 0
-1000 0 1000
0.00093 0.34
SPEN
0.5 0.25 0
-1000 0 1000
0.098 0.76
LMAN1L
0.5 0.25 0
-1000 0 1000
0.07 0.73
TMEM230
0.3 0.15 0
-1000 0 1000
0.029 0.54
CDC2L1
0.4 0.2 0
-1000 0 1000
0.076 0.84
SNX4
0.3 0.15 0
-1000 0 1000
0.0027 0.65
RABGGTB
0.5 0.25 0
-1000 0 1000
0.13 0.8
ILF3
0.6 0.3 0
-1000 0 1000
0.17 0.98
DDX42
0.5 0.25 0
-1000 0 1000
0.17 1
ENSGALG00000042782
0.6 0.3 0
-1000 0 1000
0.17 0.97
CD3E
0.16 0.08 0
-1000 0 1000
0.00012 0.31
NETO2
0.3 0.15 0
-1000 0 1000
0.0042 0.4
SUCLA2
0.5 0.25 0
-1000 0 1000
0.038 0.75
ACTB
3 1.5 0
-1000 0 1000
3.3 3.7
ATP1B1
0.4 0.2 0
-1000 0 1000
0.04 0.61
RANBP1
1.6 0.8 0
-1000 0 1000
1.3 2
GREB1L
0.3 0.15 0
-1000 0 1000
0.0054 0.52
EIF2B2
0.6 0.3 0
-1000 0 1000
0.2 0.99
CD276
0.5 0.25 0
-1000 0 1000
0.11 0.84
PUDP
0.16 0.08 0
-1000 0 1000
0.0011 0.33
GPBP1L1
0.4 0.2 0
-1000 0 1000
0.029 0.78
PPP2R5A
0.4 0.2 0
-1000 0 1000
0.073 0.81
ENSGALG00000005464
0.4 0.2 0
-1000 0 1000
0.028 0.67
TMTC3
0.3 0.15 0
-1000 0 1000
0.01 0.75
GLRX5
0.6 0.3 0
-1000 0 1000
0.15 1.1
CARNMT1
0.3 0.15 0
-1000 0 1000
0.029 0.55
HMGCS1
0.3 0.15 0
-1000 0 1000
0.0072 0.51
TMEM165
0.2 0.1 0
-1000 0 1000
0.0052 0.41
SLC2A1
0.4 0.2 0
-1000 0 1000
0.019 0.63

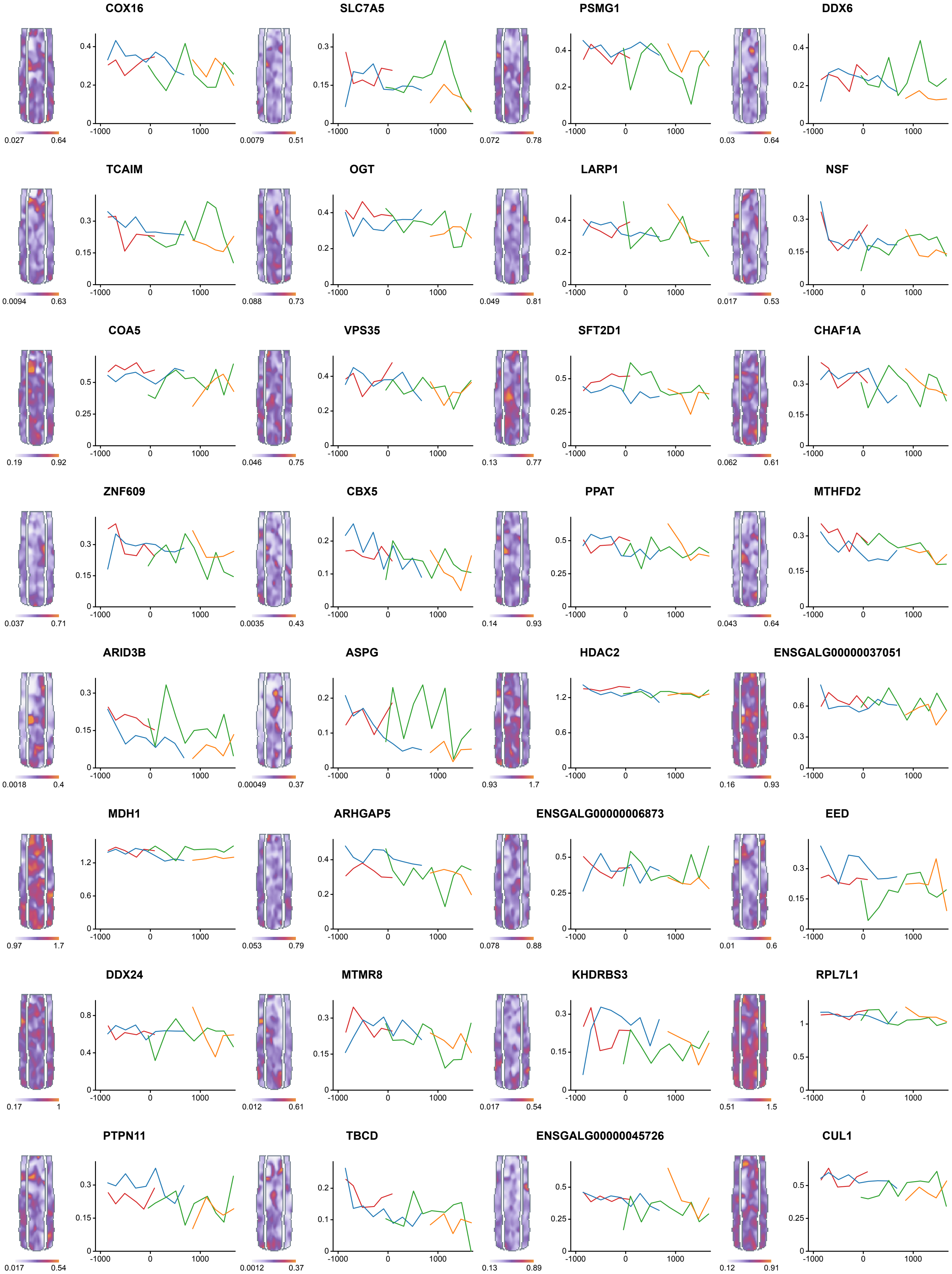

COX16
0.4
0.2
0
-1000 0 1000
0.027 0.64
SLC7A5
0.3
0.15
0
-1000 0 1000
0.0079 0.51
PSMG1
0.4
0.2
0
-1000 0 1000
0.072 0.78
DDX6
0.4
0.2
0
-1000 0 1000
0.03 0.64
TCAIM
0.3
0.15
0
-1000 0 1000
0.0094 0.63
OGT
0.4
0.2
0
-1000 0 1000
0.088 0.73
LARP1
0.4
0.2
0
-1000 0 1000
0.049 0.81
NSF
0.3
0.15
0
-1000 0 1000
0.017 0.53
COA5
0.5
0.25
0
-1000 0 1000
0.19 0.92
VPS35
0.4
0.2
0
-1000 0 1000
0.046 0.75
SFT2D1
0.5
0.25
0
-1000 0 1000
0.13 0.77
CHAF1A
0.3
0.15
0
-1000 0 1000
0.062 0.61
ZNF609
0.3
0.15
0
-1000 0 1000
0.037 0.71
CBX5
0.2
0.1
0
-1000 0 1000
0.0035 0.43
PPAT
0.5
0.25
0
-1000 0 1000
0.14 0.93
MTHFD2
0.3
0.15
0
-1000 0 1000
0.043 0.64
ARID3B
0.3
0.15
0
-1000 0 1000
0.0018 0.4
ASPG
0.2
0.1
0
-1000 0 1000
0.00049 0.37
HDAC2
1.2
0.6
0
-1000 0 1000
0.93 1.7
ENSGALG00000037051
0.6
0.3
0
-1000 0 1000
0.16 0.93
MDH1
1.2
0.6
0
-1000 0 1000
0.97 1.7
ARHGAP5
0.4
0.2
0
-1000 0 1000
0.053 0.79
ENSGALG00000006873
0.5
0.25
0
-1000 0 1000
0.078 0.88
EED
0.3
0.15
0
-1000 0 1000
0.01 0.6
DDX24
0.8
0.4
0
-1000 0 1000
0.17 1
MTMR8
0.3
0.15
0
-1000 0 1000
0.012 0.61
KHDRBS3
0.3
0.15
0
-1000 0 1000
0.017 0.54
RPL7L1
1
0.5
0
-1000 0 1000
0.51 1.5
PTPN11
0.3
0.15
0
-1000 0 1000
0.017 0.54
TBCD
0.2
0.1
0
-1000 0 1000
0.0012 0.37
ENSGALG00000045726
0.5
0.25
0
-1000 0 1000
0.13 0.89
CUL1
0.5
0.25
0
-1000 0 1000
0.12 0.91

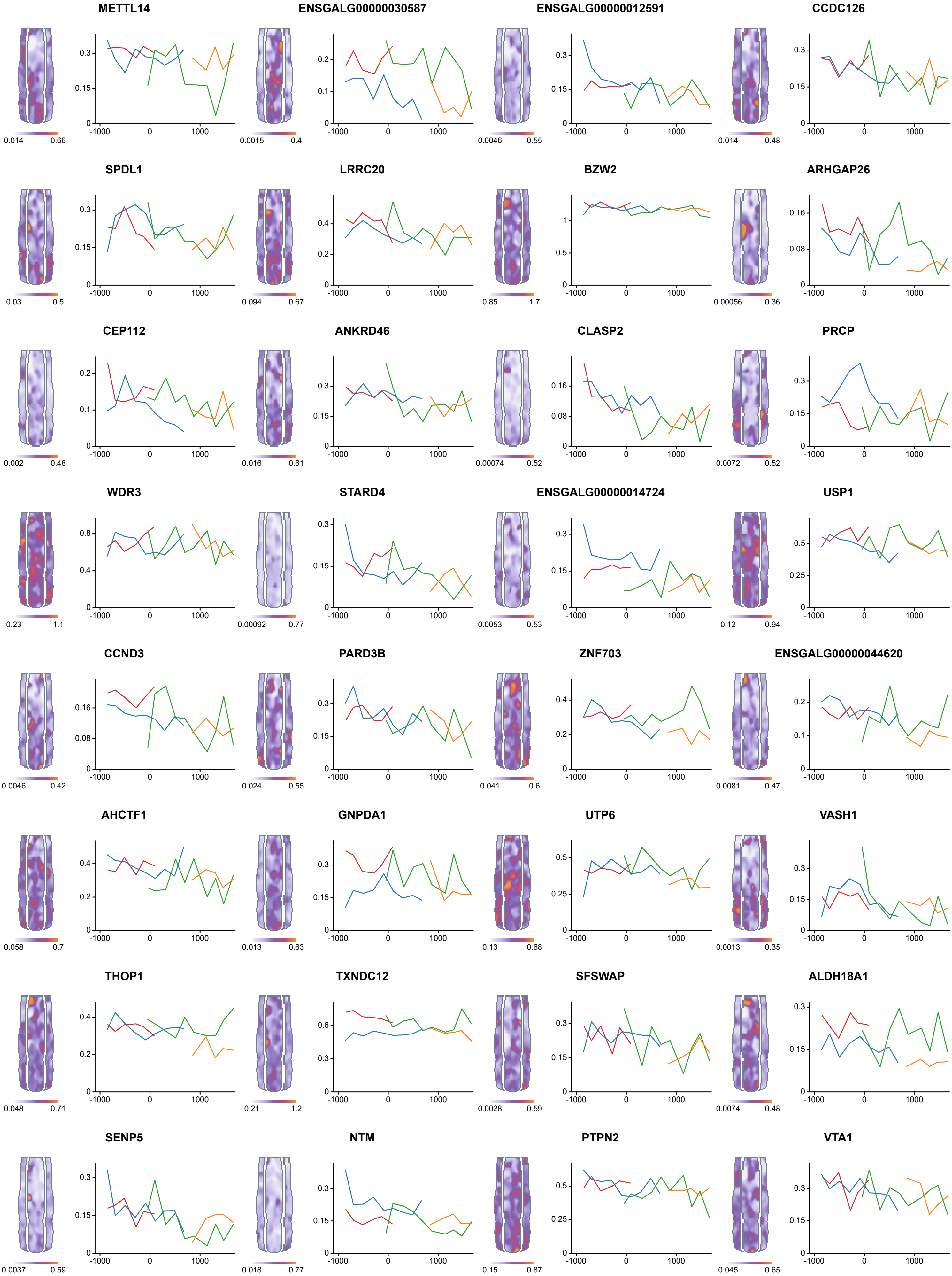

METTL14
0.3 0.15 0
-1000 0 1000
0.014 0.66

ENSGALG00000030587
0.2 0.1 0
-1000 0 1000
0.0015 0.4

ENSGALG00000012591
0.3 0.15 0
-1000 0 1000
0.0046 0.55

CCDC126
0.3 0.15 0
-1000 0 1000
0.014 0.48

SPDL1
0.3 0.15 0
-1000 0 1000
0.03 0.5

LRRC20
0.4 0.2 0
-1000 0 1000
0.094 0.67

BZW2
1 0.5 0
-1000 0 1000
0.85 1.7

ARHGAP26
0.16 0.08 0
-1000 0 1000
0.00056 0.36

CEP112
0.2 0.1 0
-1000 0 1000
0.002 0.48

ANKRD46
0.3 0.15 0
-1000 0 1000
0.016 0.61

CLASP2
0.16 0.08 0
-1000 0 1000
0.00074 0.52

PRCP
0.3 0.15 0
-1000 0 1000
0.0072 0.52

WDR3
0.8 0.4 0
-1000 0 1000
0.23 1.1

STARD4
0.3 0.15 0
-1000 0 1000
0.00092 0.77

ENSGALG00000014724
0.3 0.15 0
-1000 0 1000
0.0053 0.53

USP1
0.5 0.25 0
-1000 0 1000
0.12 0.94

CCND3
0.16 0.08 0
-1000 0 1000
0.0046 0.42

PARD3B
0.3 0.15 0
-1000 0 1000
0.024 0.55

ZNF703
0.4 0.2 0
-1000 0 1000
0.041 0.6

ENSGALG00000044620
0.2 0.1 0
-1000 0 1000
0.0081 0.47

AHCTF1
0.4 0.2 0
-1000 0 1000
0.058 0.7

GNPDA1
0.3 0.15 0
-1000 0 1000
0.013 0.63

UTP6
0.5 0.25 0
-1000 0 1000
0.13 0.68

VASH1
0.3 0.15 0
-1000 0 1000
0.0013 0.35

THOP1
0.4 0.2 0
-1000 0 1000
0.048 0.71

TXNDC12
0.6 0.3 0
-1000 0 1000
0.21 1.2

SFSWAP
0.3 0.15 0
-1000 0 1000
0.0028 0.59

ALDH18A1
0.3 0.15 0
-1000 0 1000
0.0074 0.48

SENP5
0.3 0.15 0
-1000 0 1000
0.0037 0.59

NTM
0.3 0.15 0
-1000 0 1000
0.018 0.77

PTPN2
0.5 0.25 0
-1000 0 1000
0.15 0.87

VTA1
0.3 0.15 0
-1000 0 1000
0.045 0.65

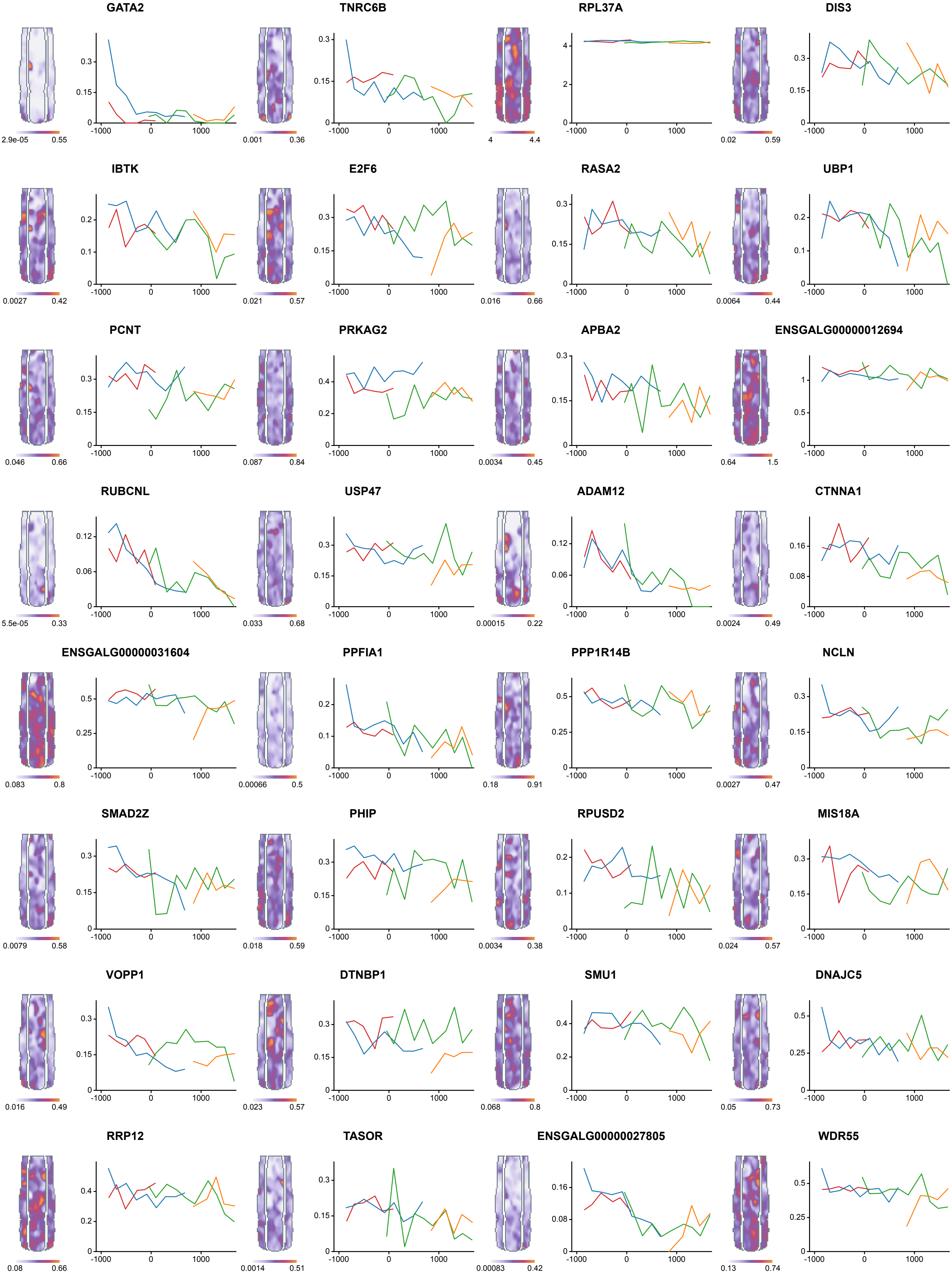

GATA2
0.3
0.15
0
-1000 0 1000
2.9e-05 0.55

TNRC6B
0.3
0.15
0
-1000 0 1000
0.001 0.36

RPL37A
4
2
0
-1000 0 1000
4 4.4

DIS3
0.3
0.15
0
-1000 0 1000
0.02 0.59

IBTK
0.2
0.1
0
-1000 0 1000
0.0027 0.42

E2F6
0.3
0.15
0
-1000 0 1000
0.021 0.57

RASA2
0.3
0.15
0
-1000 0 1000
0.016 0.66

UBP1
0.2
0.1
0
-1000 0 1000
0.0064 0.44

PCNT
0.3
0.15
0
-1000 0 1000
0.046 0.66

PRKAG2
0.4
0.2
0
-1000 0 1000
0.087 0.84

APBA2
0.3
0.15
0
-1000 0 1000
0.0034 0.45

ENSGALG00000012694
1
0.5
0
-1000 0 1000
0.64 1.5

RUBCNL
0.12
0.06
0
-1000 0 1000
5.5e-05 0.33

USP47
0.3
0.15
0
-1000 0 1000
0.033 0.68

ADAM12
0.12
0.06
0
-1000 0 1000
0.00015 0.22

CTNNA1
0.16
0.08
0
-1000 0 1000
0.0024 0.49

ENSGALG00000031604
0.5
0.25
0
-1000 0 1000
0.083 0.8

PPFIA1
0.2
0.1
0
-1000 0 1000
0.00066 0.5

PPP1R14B
0.5
0.25
0
-1000 0 1000
0.18 0.91

NCLN
0.3
0.15
0
-1000 0 1000
0.0027 0.47

SMAD2Z
0.3
0.15
0
-1000 0 1000
0.0079 0.58

PHIP
0.3
0.15
0
-1000 0 1000
0.018 0.59

RPUSD2
0.2
0.1
0
-1000 0 1000
0.0034 0.38

MIS18A
0.3
0.15
0
-1000 0 1000
0.024 0.57

VOPP1
0.3
0.15
0
-1000 0 1000
0.016 0.49

DTNBP1
0.3
0.15
0
-1000 0 1000
0.023 0.57

SMU1
0.4
0.2
0
-1000 0 1000
0.068 0.8

DNAJC5
0.5
0.25
0
-1000 0 1000
0.05 0.73

RRP12
0.4
0.2
0
-1000 0 1000
0.08 0.66

TASOR
0.3
0.15
0
-1000 0 1000
0.0014 0.51

ENSGALG00000027805
0.16
0.08
0
-1000 0 1000
0.00083 0.42

WDR55
0.5
0.25
0
-1000 0 1000
0.13 0.74

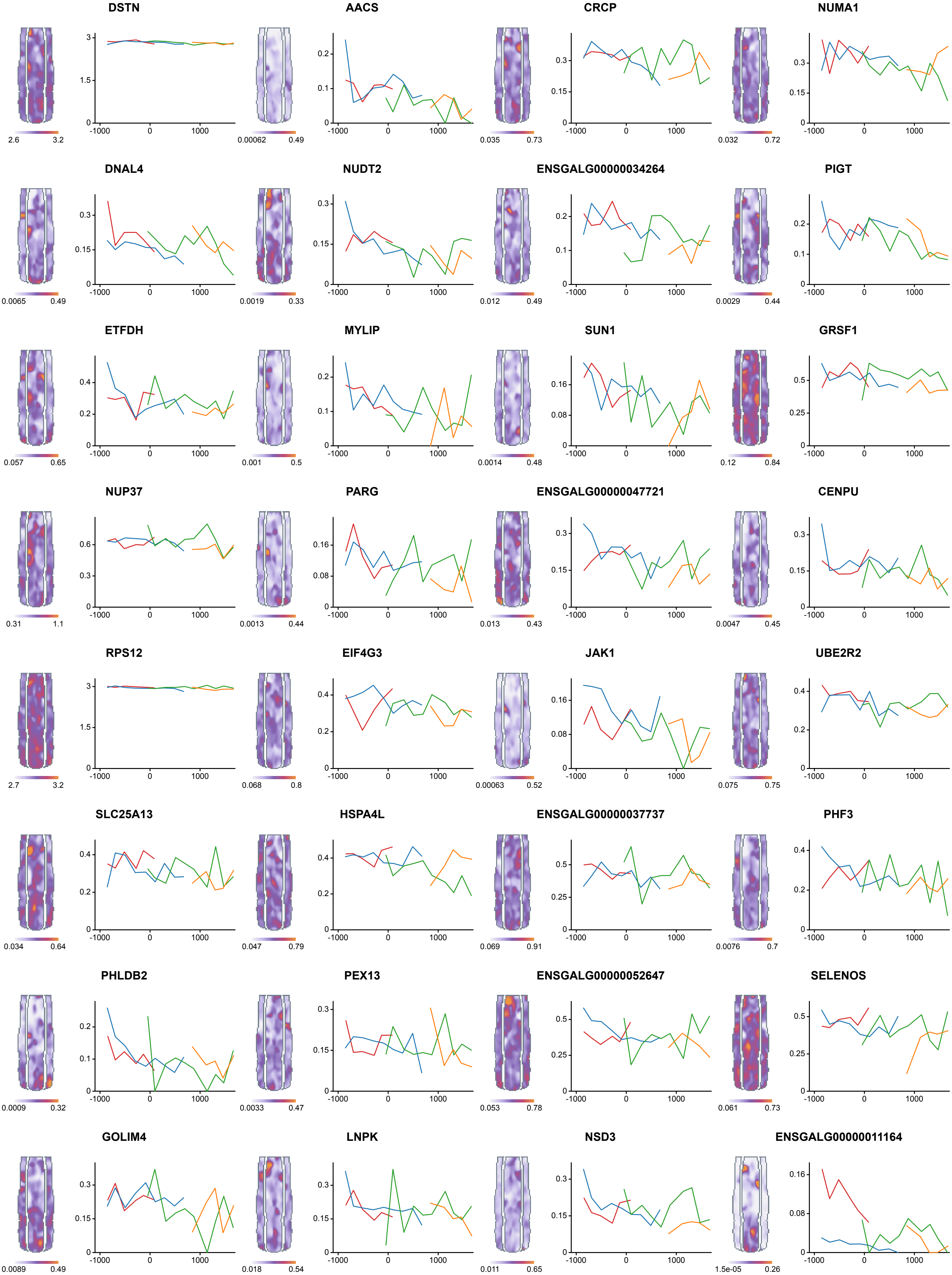

DSTN
3
1.5
0
-1000 0 1000
2.6 3.2

AACS
0.2
0.1
0
-1000 0 1000
0.00062 0.49

CRCP
0.3
0.15
0
-1000 0 1000
0.035 0.73

NUMA1
0.3
0.15
0
-1000 0 1000
0.032 0.72

DNAL4
0.3
0.15
0
-1000 0 1000
0.0065 0.49

NUDT2
0.3
0.15
0
-1000 0 1000
0.0019 0.33

ENSGALG00000034264
0.2
0.1
0
-1000 0 1000
0.012 0.49

PIGT
0.2
0.1
0
-1000 0 1000
0.0029 0.44

ETFDH
0.4
0.2
0
-1000 0 1000
0.057 0.65

MYLIP
0.2
0.1
0
-1000 0 1000
0.001 0.5

SUN1
0.16
0.08
0
-1000 0 1000
0.0014 0.48

GRSF1
0.5
0.25
0
-1000 0 1000
0.12 0.84

NUP37
0.6
0.3
0
-1000 0 1000
0.31 1.1

PARG
0.16
0.08
0
-1000 0 1000
0.0013 0.44

ENSGALG00000047721
0.3
0.15
0
-1000 0 1000
0.013 0.43

CENPU
0.3
0.15
0
-1000 0 1000
0.0047 0.45

RPS12
3
1.5
0
-1000 0 1000
2.7 3.2

EIF4G3
0.4
0.2
0
-1000 0 1000
0.068 0.8

JAK1
0.16
0.08
0
-1000 0 1000
0.00063 0.52

UBE2R2
0.4
0.2
0
-1000 0 1000
0.075 0.75

SLC25A13
0.4
0.2
0
-1000 0 1000
0.034 0.64

HSPA4L
0.4
0.2
0
-1000 0 1000
0.047 0.79

ENSGALG00000037737
0.5
0.25
0
-1000 0 1000
0.069 0.91

PHF3
0.4
0.2
0
-1000 0 1000
0.0076 0.7

PHLDB2
0.2
0.1
0
-1000 0 1000
0.0009 0.32

PEX13
0.3
0.15
0
-1000 0 1000
0.0033 0.47

ENSGALG00000052647
0.5
0.25
0
-1000 0 1000
0.053 0.78

SELENOS
0.5
0.25
0
-1000 0 1000
0.061 0.73

GOLIM4
0.3
0.15
0
-1000 0 1000
0.0089 0.49

LNPK
0.3
0.15
0
-1000 0 1000
0.018 0.54

NSD3
0.3
0.15
0
-1000 0 1000
0.011 0.65

ENSGALG00000011164
0.16
0.08
0
-1000 0 1000
1.5e-05 0.26

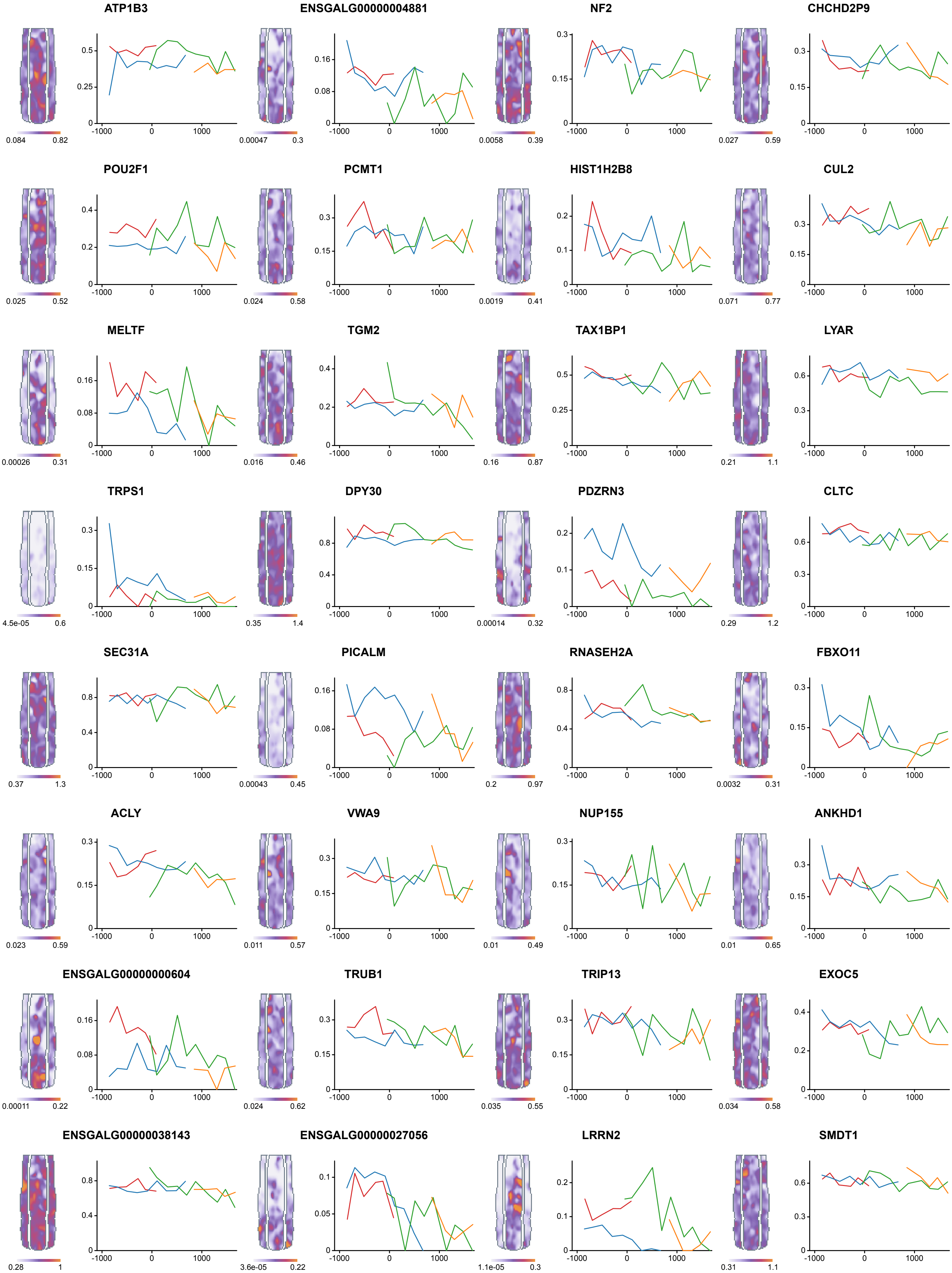

ATP1B3
0.5
0.25
0
-1000 0 1000
0.084 0.82

ENSGALG00000004881
0.16
0.08
0
-1000 0 1000
0.00047 0.3

NF2
0.3
0.15
0
-1000 0 1000
0.0058 0.39

CHCHD2P9
0.3
0.15
0
-1000 0 1000
0.027 0.59

POU2F1
0.4
0.2
0
-1000 0 1000
0.025 0.52

PCMT1
0.3
0.15
0
-1000 0 1000
0.024 0.58

HIST1H2B8
0.2
0.1
0
-1000 0 1000
0.0019 0.41

CUL2
0.3
0.15
0
-1000 0 1000
0.071 0.77

MELTF
0.16
0.08
0
-1000 0 1000
0.00026 0.31

TGM2
0.4
0.2
0
-1000 0 1000
0.016 0.46

TAX1BP1
0.5
0.25
0
-1000 0 1000
0.16 0.87

LYAR
0.6
0.3
0
-1000 0 1000
0.21 1.1

TRPS1
0.3
0.15
0
-1000 0 1000
4.5e-05 0.6

DPY30
0.8
0.4
0
-1000 0 1000
0.35 1.4

PDZRN3
0.2
0.1
0
-1000 0 1000
0.00014 0.32

CLTC
0.6
0.3
0
-1000 0 1000
0.29 1.2

SEC31A
0.8
0.4
0
-1000 0 1000
0.37 1.3

PICALM
0.16
0.08
0
-1000 0 1000
0.00043 0.45

RNASEH2A
0.8
0.4
0
-1000 0 1000
0.2 0.97

FBXO11
0.3
0.15
0
-1000 0 1000
0.0032 0.31

ACLY
0.3
0.15
0
-1000 0 1000
0.023 0.59

VWA9
0.3
0.15
0
-1000 0 1000
0.011 0.57

NUP155
0.3
0.15
0
-1000 0 1000
0.01 0.49

ANKHD1
0.3
0.15
0
-1000 0 1000
0.01 0.65

ENSGALG00000000604
0.16
0.08
0
-1000 0 1000
0.00011 0.22

TRUB1
0.3
0.15
0
-1000 0 1000
0.024 0.62

TRIP13
0.3
0.15
0
-1000 0 1000
0.035 0.55

EXOC5
0.4
0.2
0
-1000 0 1000
0.034 0.58

ENSGALG00000038143
0.8
0.4
0
-1000 0 1000
0.28 1

ENSGALG00000027056
0.1
0.05
0
-1000 0 1000
3.6e-05 0.22

LRRN2
0.2
0.1
0
-1000 0 1000
1.1e-05 0.3

SMDT1
0.6
0.3
0
-1000 0 1000
0.31 1.1

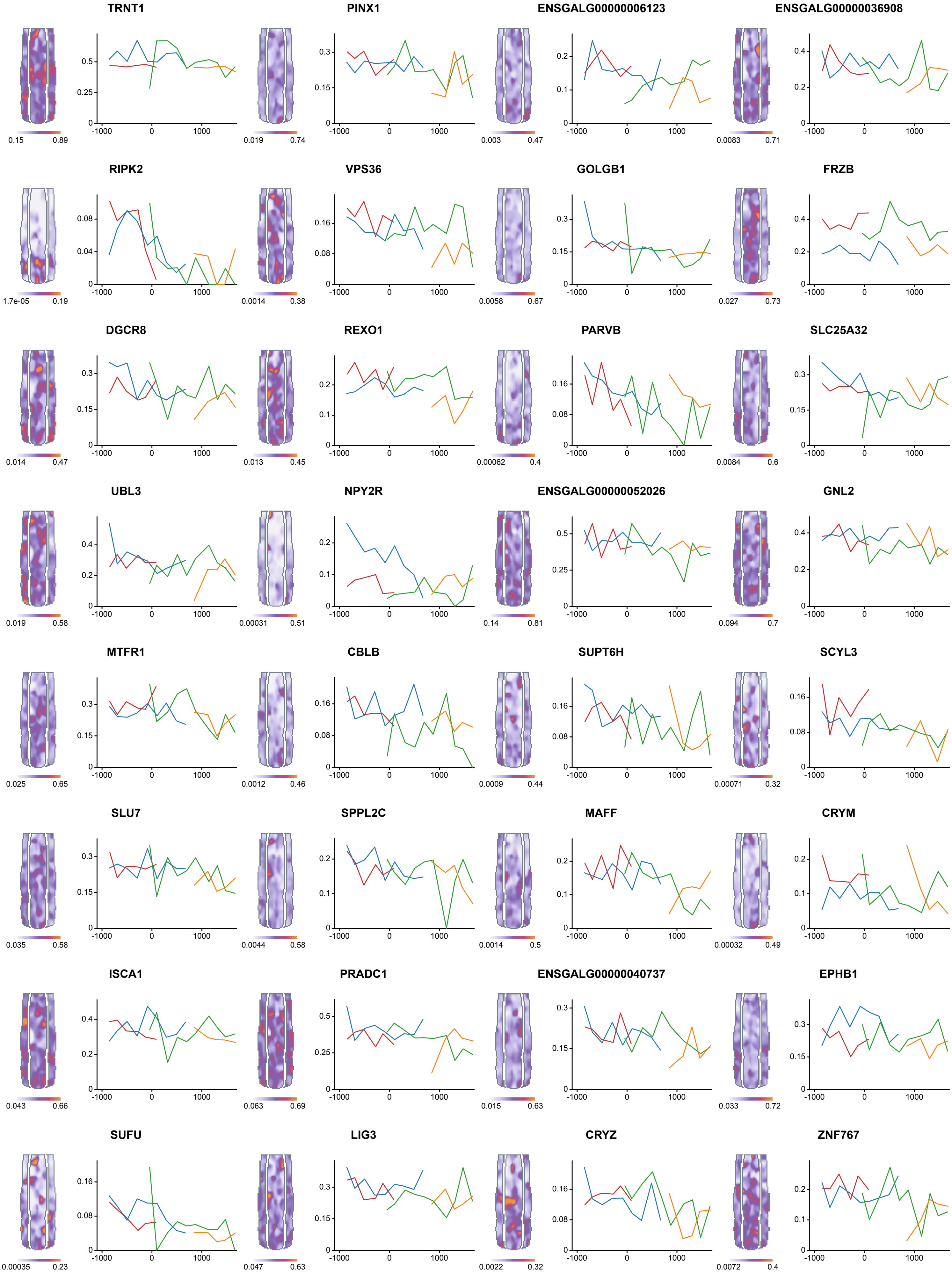

TRNT1
0.5
0.25
0
-1000 0 1000
0.15 0.89

PINX1
0.3
0.15
0
-1000 0 1000
0.019 0.74

ENSGALG00000006123
0.2
0.1
0
-1000 0 1000
0.003 0.47

ENSGALG00000036908
0.4
0.2
0
-1000 0 1000
0.0083 0.71

RIPK2
0.08
0.04
0
-1000 0 1000
1.7e-05 0.19

VPS36
0.16
0.08
0
-1000 0 1000
0.0014 0.38

GOLGB1
0.3
0.15
0
-1000 0 1000
0.0058 0.67

FRZB
0.4
0.2
0
-1000 0 1000
0.027 0.73

DGCR8
0.3
0.15
0
-1000 0 1000
0.014 0.47

REXO1
0.2
0.1
0
-1000 0 1000
0.013 0.45

PARVB
0.16
0.08
0
-1000 0 1000
0.00062 0.4

SLC25A32
0.3
0.15
0
-1000 0 1000
0.0084 0.6

UBL3
0.4
0.2
0
-1000 0 1000
0.019 0.58

NPY2R
0.2
0.1
0
-1000 0 1000
0.00031 0.51

ENSGALG00000052026
0.5
0.25
0
-1000 0 1000
0.14 0.81

GNL2
0.4
0.2
0
-1000 0 1000
0.094 0.7

MTFR1
0.3
0.15
0
-1000 0 1000
0.025 0.65

CBLB
0.16
0.08
0
-1000 0 1000
0.0012 0.46

SUPT6H
0.16
0.08
0
-1000 0 1000
0.0009 0.44

SCYL3
0.16
0.08
0
-1000 0 1000
0.00071 0.32

SLU7
0.3
0.15
0
-1000 0 1000
0.035 0.58

SPPL2C
0.2
0.1
0
-1000 0 1000
0.0044 0.58

MAFF
0.2
0.1
0
-1000 0 1000
0.0014 0.5

CRYM
0.2
0.1
0
-1000 0 1000
0.00032 0.49

ISCA1
0.4
0.2
0
-1000 0 1000
0.043 0.66

PRADC1
0.5
0.25
0
-1000 0 1000
0.063 0.69

ENSGALG00000040737
0.3
0.15
0
-1000 0 1000
0.015 0.63

EPHB1
0.3
0.15
0
-1000 0 1000
0.033 0.72

SUFU
0.16
0.08
0
-1000 0 1000
0.00035 0.23

LIG3
0.3
0.15
0
-1000 0 1000
0.047 0.63

CRYZ
0.16
0.08
0
-1000 0 1000
0.0022 0.32

ZNF767
0.2
0.1
0
-1000 0 1000
0.0072 0.4

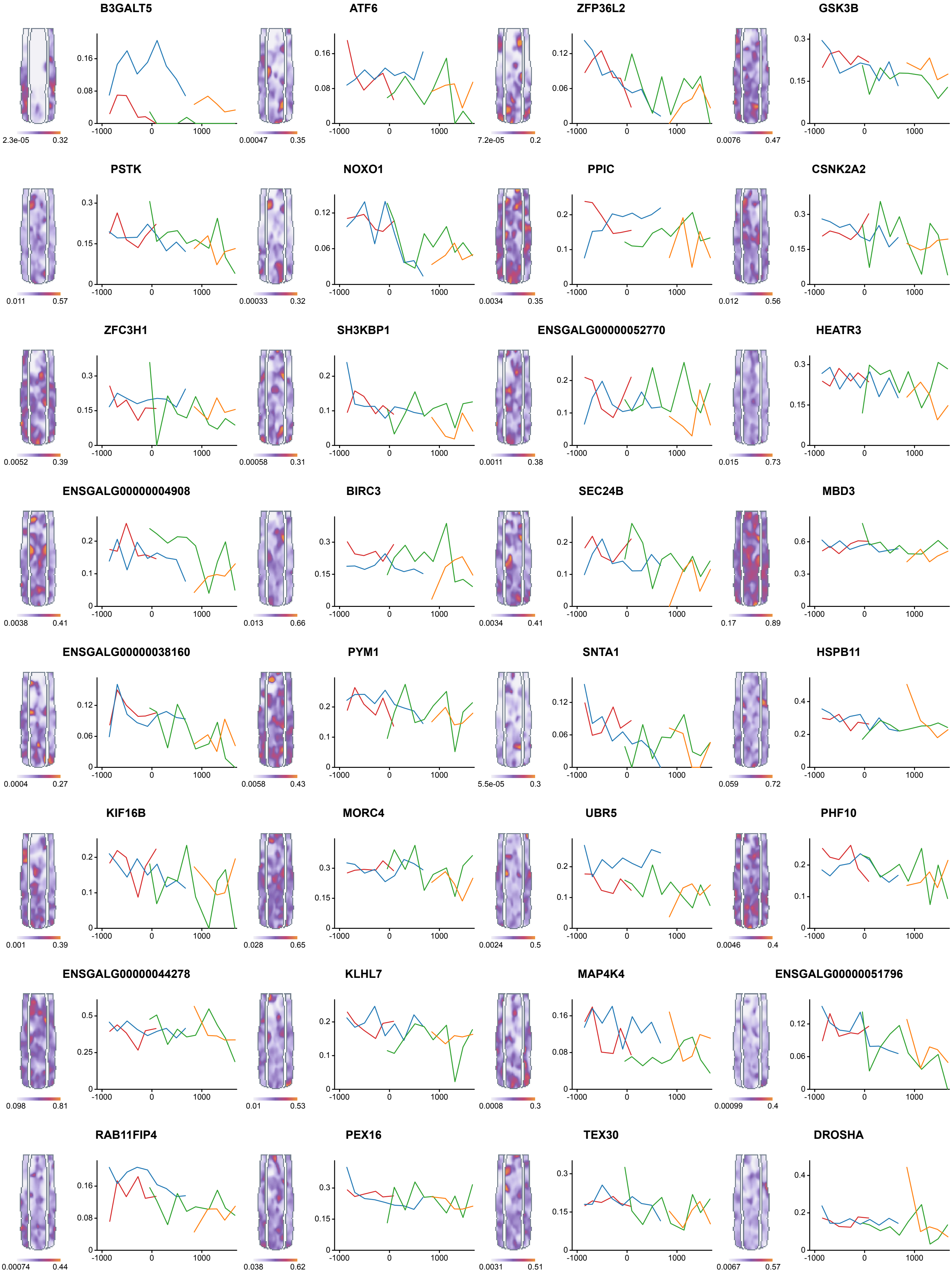

B3GALT5
0.16
0.08
0
-1000 0 1000
2.3e-05 0.32

ATF6
0.16
0.08
0
-1000 0 1000
0.00047 0.35

ZFP36L2
0.12
0.06
0
-1000 0 1000
7.2e-05 0.2

GSK3B
0.3
0.15
0
-1000 0 1000
0.0076 0.47

PSTK
0.3
0.15
0
-1000 0 1000
0.011 0.57

NOXO1
0.12
0.06
0
-1000 0 1000
0.00033 0.32

PPIC
0.2
0.1
0
-1000 0 1000
0.0034 0.35

CSNK2A2
0.3
0.15
0
-1000 0 1000
0.012 0.56

ZFC3H1
0.3
0.15
0
-1000 0 1000
0.0052 0.39

SH3KBP1
0.2
0.1
0
-1000 0 1000
0.00058 0.31

ENSGALG00000052770
0.2
0.1
0
-1000 0 1000
0.0011 0.38

HEATR3
0.3
0.15
0
-1000 0 1000
0.015 0.73

ENSGALG00000004908
0.2
0.1
0
-1000 0 1000
0.0038 0.41

BIRC3
0.3
0.15
0
-1000 0 1000
0.013 0.66

SEC24B
0.2
0.1
0
-1000 0 1000
0.0034 0.41

MBD3
0.6
0.3
0
-1000 0 1000
0.17 0.89

ENSGALG00000038160
0.12
0.06
0
-1000 0 1000
0.0004 0.27

PYM1
0.2
0.1
0
-1000 0 1000
0.0058 0.43

SNTA1
0.12
0.06
0
-1000 0 1000
5.5e-05 0.3

HSPB11
0.4
0.2
0
-1000 0 1000
0.059 0.72

KIF16B
0.2
0.1
0
-1000 0 1000
0.001 0.39

MORC4
0.3
0.15
0
-1000 0 1000
0.028 0.65

UBR5
0.2
0.1
0
-1000 0 1000
0.0024 0.5

PHF10
0.2
0.1
0
-1000 0 1000
0.0046 0.4

ENSGALG00000044278
0.5
0.25
0
-1000 0 1000
0.098 0.81

KLHL7
0.2
0.1
0
-1000 0 1000
0.01 0.53

MAP4K4
0.16
0.08
0
-1000 0 1000
0.0008 0.3

ENSGALG00000051796
0.12
0.06
0
-1000 0 1000
0.00099 0.4

RAB11FIP4
0.16
0.08
0
-1000 0 1000
0.00074 0.44

PEX16
0.3
0.15
0
-1000 0 1000
0.038 0.62

TEX30
0.3
0.15
0
-1000 0 1000
0.0031 0.51

DROSHA
0.4
0.2
0
-1000 0 1000
0.0067 0.57

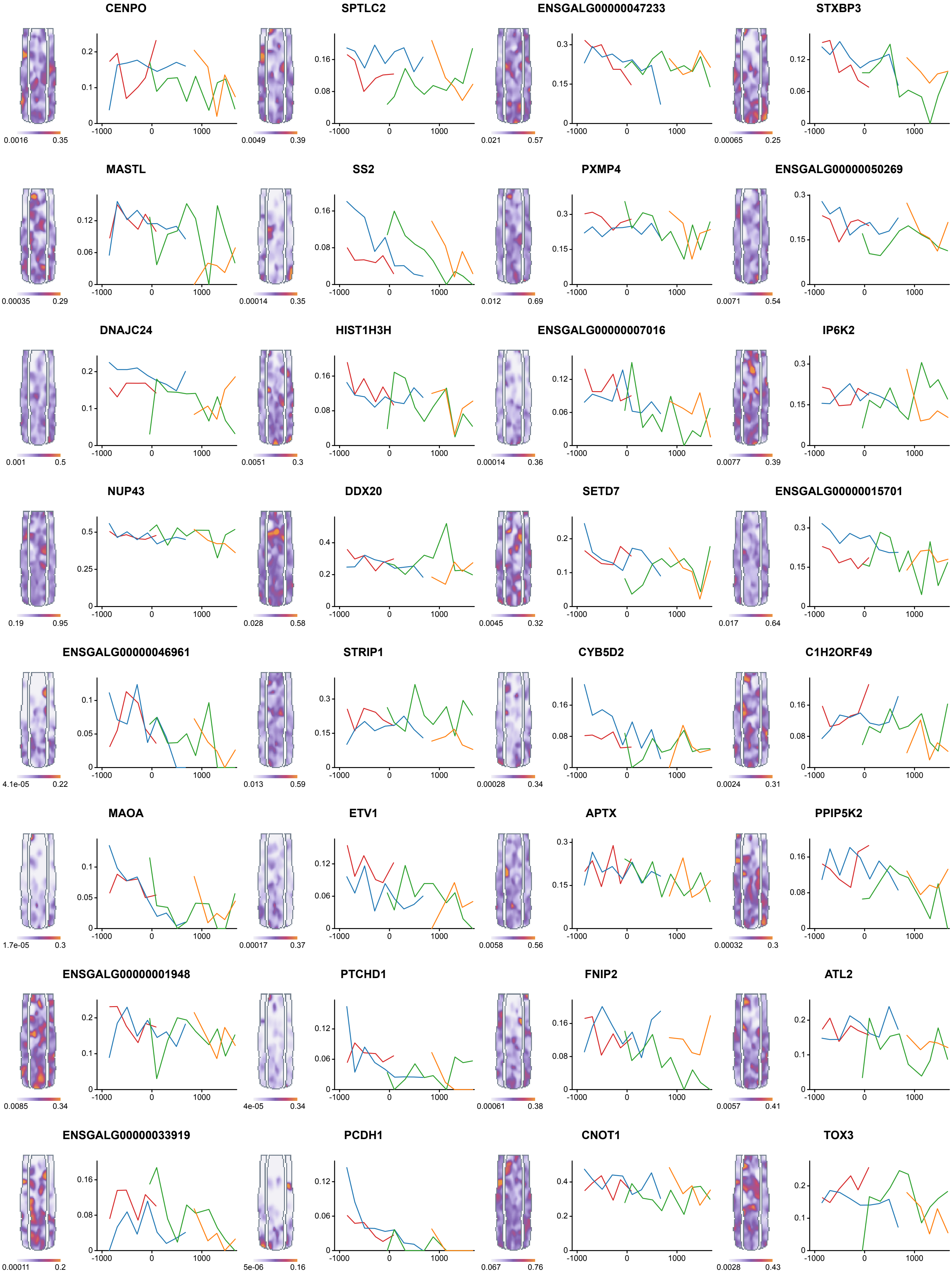

CENPO
0.2
0.1
0
-1000 0 1000
0.0016 0.35
SPTLC2
0.16
0.08
0
-1000 0 1000
0.0049 0.39
ENSGALG00000047233
0.3
0.15
0
-1000 0 1000
0.021 0.57
STXBP3
0.12
0.06
0
-1000 0 1000
0.00065 0.25
MASTL
0.12
0.06
0
-1000 0 1000
0.00035 0.29
SS2
0.16
0.08
0
-1000 0 1000
0.00014 0.35
PXMP4
0.3
0.15
0
-1000 0 1000
0.012 0.69
ENSGALG00000050269
0.3
0.15
0
-1000 0 1000
0.0071 0.54
DNAJC24
0.2
0.1
0
-1000 0 1000
0.001 0.5
HIST1H3H
0.16
0.08
0
-1000 0 1000
0.0051 0.3
ENSGALG00000007016
0.12
0.06
0
-1000 0 1000
0.00014 0.36
IP6K2
0.3
0.15
0
-1000 0 1000
0.0077 0.39
NUP43
0.5
0.25
0
-1000 0 1000
0.19 0.95
DDX20
0.4
0.2
0
-1000 0 1000
0.028 0.58
SETD7
0.2
0.1
0
-1000 0 1000
0.0045 0.32
ENSGALG00000015701
0.3
0.15
0
-1000 0 1000
0.017 0.64
ENSGALG00000046961
0.1
0.05
0
-1000 0 1000
4.1e-05 0.22
STRIP1
0.3
0.15
0
-1000 0 1000
0.013 0.59
CYB5D2
0.16
0.08
0
-1000 0 1000
0.00028 0.34
C1H2ORF49
0.16
0.08
0
-1000 0 1000
0.0024 0.31
MAOA
0.1
0.05
0
-1000 0 1000
1.7e-05 0.3
ETV1
0.12
0.06
0
-1000 0 1000
0.00017 0.37
APTX
0.3
0.15
0
-1000 0 1000
0.0058 0.56
PPIP5K2
0.16
0.08
0
-1000 0 1000
0.00032 0.3
ENSGALG00000001948
0.2
0.1
0
-1000 0 1000
0.0085 0.34
PTCHD1
0.12
0.06
0
-1000 0 1000
4e-05 0.34
FNIP2
0.16
0.08
0
-1000 0 1000
0.00061 0.38
ATL2
0.2
0.1
0
-1000 0 1000
0.0057 0.41
ENSGALG00000033919
0.16
0.08
0
-1000 0 1000
0.00011 0.2
PCDH1
0.12
0.06
0
-1000 0 1000
5e-06 0.16
CNOT1
0.4
0.2
0
-1000 0 1000
0.067 0.76
TOX3
0.2
0.1
0
-1000 0 1000
0.0028 0.43

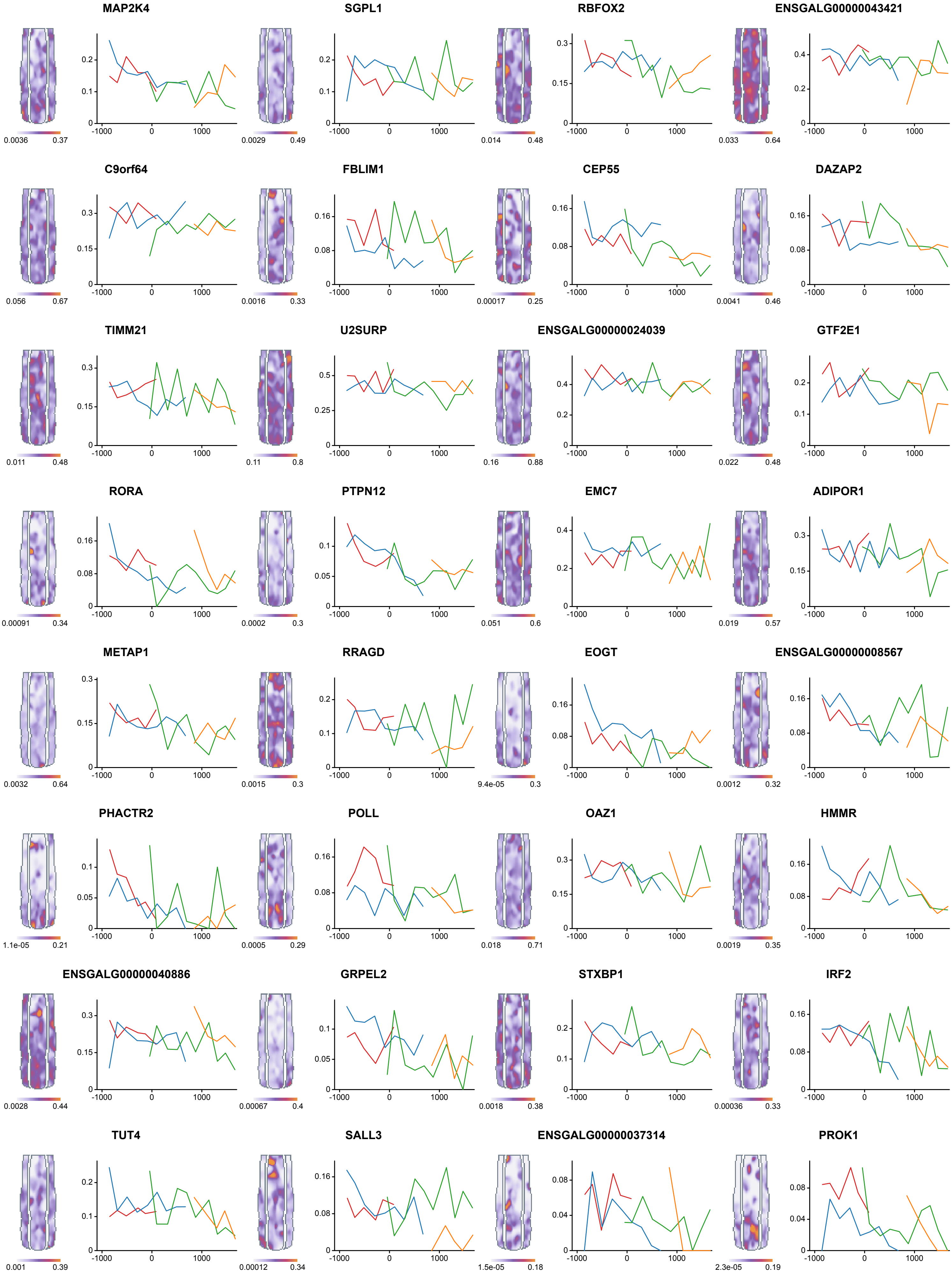

MAP2K4
0.2
0.1
0
-1000 0 1000
0.0036 0.37
SGPL1
0.2
0.1
0
-1000 0 1000
0.0029 0.49
RBFOX2
0.3
0.15
0
-1000 0 1000
0.014 0.48
ENSGALG00000043421
0.4
0.2
0
-1000 0 1000
0.033 0.64
C9orf64
0.3
0.15
0
-1000 0 1000
0.056 0.67
FBLIM1
0.16
0.08
0
-1000 0 1000
0.0016 0.33
CEP55
0.16
0.08
0
-1000 0 1000
0.00017 0.25
DAZAP2
0.16
0.08
0
-1000 0 1000
0.0041 0.46
TIMM21
0.3
0.15
0
-1000 0 1000
0.011 0.48
U2SURP
0.5
0.25
0
-1000 0 1000
0.11 0.8
ENSGALG00000024039
0.4
0.2
0
-1000 0 1000
0.16 0.88
GTF2E1
0.2
0.1
0
-1000 0 1000
0.022 0.48
RORA
0.16
0.08
0
-1000 0 1000
0.00091 0.34
PTPN12
0.1
0.05
0
-1000 0 1000
0.0002 0.3
EMC7
0.4
0.2
0
-1000 0 1000
0.051 0.6
ADIPOR1
0.3
0.15
0
-1000 0 1000
0.019 0.57
METAP1
0.3
0.15
0
-1000 0 1000
0.0032 0.64
RRAGD
0.2
0.1
0
-1000 0 1000
0.0015 0.3
EOGT
0.16
0.08
0
-1000 0 1000
9.4e-05 0.3
ENSGALG00000008567
0.16
0.08
0
-1000 0 1000
0.0012 0.32
PHACTR2
0.1
0.05
0
-1000 0 1000
1.1e-05 0.21
POLL
0.16
0.08
0
-1000 0 1000
0.0005 0.29
OAZ1
0.3
0.15
0
-1000 0 1000
0.018 0.71
HMMR
0.16
0.08
0
-1000 0 1000
0.0019 0.35
ENSGALG00000040886
0.3
0.15
0
-1000 0 1000
0.0028 0.44
GRPEL2
0.1
0.05
0
-1000 0 1000
0.00067 0.4
STXBP1
0.2
0.1
0
-1000 0 1000
0.0018 0.38
IRF2
0.16
0.08
0
-1000 0 1000
0.00036 0.33
TUT4
0.2
0.1
0
-1000 0 1000
0.001 0.39
SALL3
0.16
0.08
0
-1000 0 1000
0.00012 0.34
ENSGALG00000037314
0.08
0.04
0
-1000 0 1000
1.5e-05 0.18
PROK1
0.08
0.04
0
-1000 0 1000
2.3e-05 0.19

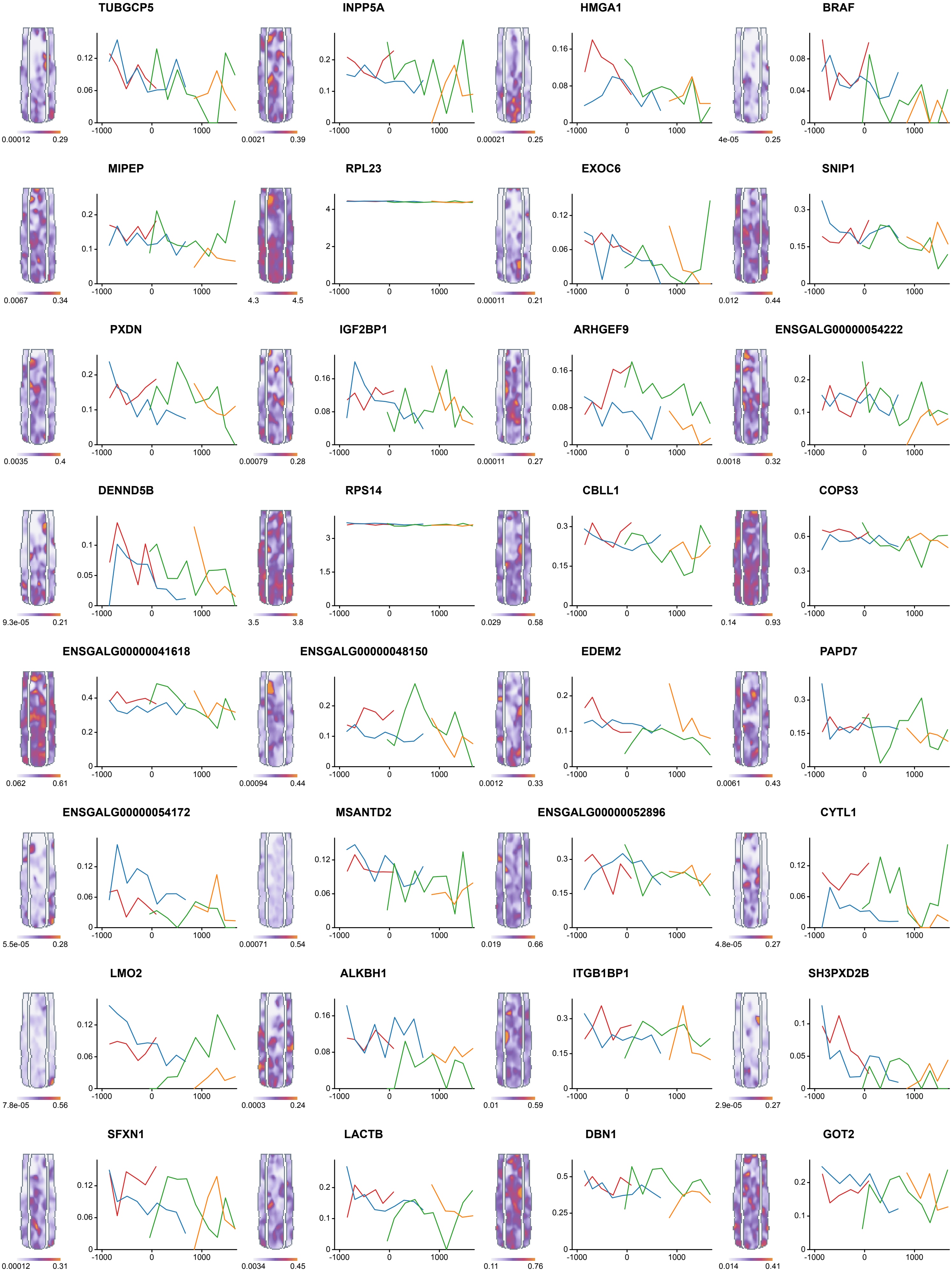

TUBGCP5
0.12 0.06 0
-1000 0 1000
0.00012 0.29

INPP5A
0.2 0.1 0
-1000 0 1000
0.0021 0.39

HMGA1
0.16 0.08 0
-1000 0 1000
0.00021 0.25

BRAF
0.08 0.04 0
-1000 0 1000
4e-05 0.25

MIPEP
0.2 0.1 0
-1000 0 1000
0.0067 0.34

RPL23
4 2 0
-1000 0 1000
4.3 4.5

EXOC6
0.12 0.06 0
-1000 0 1000
0.00011 0.21

SNIP1
0.3 0.15 0
-1000 0 1000
0.012 0.44

PXDN
0.2 0.1 0
-1000 0 1000
0.0035 0.4

IGF2BP1
0.16 0.08 0
-1000 0 1000
0.00079 0.28

ARHGEF9
0.16 0.08 0
-1000 0 1000
0.00011 0.27

ENSGALG00000054222
0.2 0.1 0
-1000 0 1000
0.0018 0.32

DENND5B
0.1 0.05 0
-1000 0 1000
9.3e-05 0.21

RPS14
3 1.5 0
-1000 0 1000
3.5 3.8

CBLL1
0.3 0.15 0
-1000 0 1000
0.029 0.58

COPS3
0.6 0.3 0
-1000 0 1000
0.14 0.93

ENSGALG00000041618
0.4 0.2 0
-1000 0 1000
0.062 0.61

ENSGALG00000048150
0.2 0.1 0
-1000 0 1000
0.00094 0.44

EDEM2
0.2 0.1 0
-1000 0 1000
0.0012 0.33

PAPD7
0.3 0.15 0
-1000 0 1000
0.0061 0.43

ENSGALG00000054172
0.12 0.06 0
-1000 0 1000
5.5e-05 0.28

MSANTD2
0.12 0.06 0
-1000 0 1000
0.00071 0.54

ENSGALG00000052896
0.3 0.15 0
-1000 0 1000
0.019 0.66

CYTL1
0.12 0.06 0
-1000 0 1000
4.8e-05 0.27

LMO2
0.12 0.06 0
-1000 0 1000
7.8e-05 0.56

ALKBH1
0.16 0.08 0
-1000 0 1000
0.0003 0.24

ITGB1BP1
0.3 0.15 0
-1000 0 1000
0.01 0.59

SH3PXD2B
0.1 0.05 0
-1000 0 1000
2.9e-05 0.27

SFXN1
0.12 0.06 0
-1000 0 1000
0.00012 0.31

LACTB
0.2 0.1 0
-1000 0 1000
0.0034 0.45

DBN1
0.5 0.25 0
-1000 0 1000
0.11 0.76

GOT2
0.2 0.1 0
-1000 0 1000
0.014 0.41

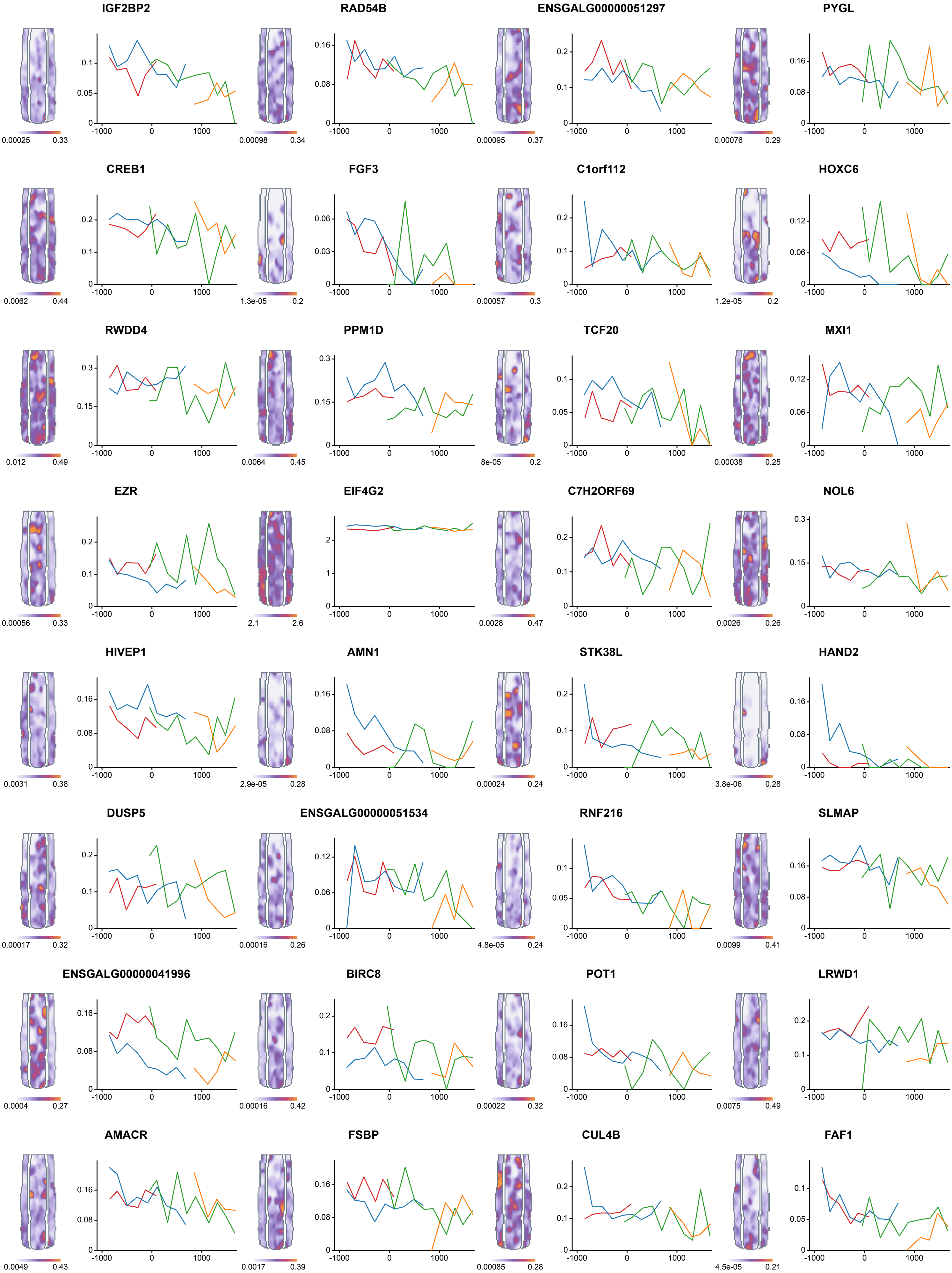

IGF2BP2
0.1
0.05
0
-1000 0 1000
0.00025 0.33

RAD54B
0.16
0.08
0
-1000 0 1000
0.00098 0.34

ENSGALG00000051297
0.2
0.1
0
-1000 0 1000
0.00095 0.37

PYGL
0.16
0.08
0
-1000 0 1000
0.00076 0.29

CREB1
0.2
0.1
0
-1000 0 1000
0.0062 0.44

FGF3
0.06
0.03
0
-1000 0 1000
1.3e-05 0.2

C1orf112
0.2
0.1
0
-1000 0 1000
0.00057 0.3

HOXC6
0.12
0.06
0
-1000 0 1000
1.2e-05 0.2

RWDD4
0.3
0.15
0
-1000 0 1000
0.012 0.49

PPM1D
0.3
0.15
0
-1000 0 1000
0.0064 0.45

TCF20
0.1
0.05
0
-1000 0 1000
8e-05 0.2

MXI1
0.12
0.06
0
-1000 0 1000
0.00038 0.25

EZR
0.2
0.1
0
-1000 0 1000
0.00056 0.33

EIF4G2
2
1
0
-1000 0 1000
2.1 2.6

C7H2ORF69
0.2
0.1
0
-1000 0 1000
0.0028 0.47

NOL6
0.3
0.15
0
-1000 0 1000
0.0026 0.26

HIVEP1
0.16
0.08
0
-1000 0 1000
0.0031 0.38

AMN1
0.16
0.08
0
-1000 0 1000
2.9e-05 0.28

STK38L
0.2
0.1
0
-1000 0 1000
0.00024 0.24

HAND2
0.16
0.08
0
-1000 0 1000
3.8e-06 0.28

DUSP5
0.2
0.1
0
-1000 0 1000
0.00017 0.32

ENSGALG00000051534
0.12
0.06
0
-1000 0 1000
0.00016 0.26

RNF216
0.1
0.05
0
-1000 0 1000
4.8e-05 0.24

SLMAP
0.16
0.08
0
-1000 0 1000
0.0099 0.41

ENSGALG00000041996
0.16
0.08
0
-1000 0 1000
0.0004 0.27

BIRC8
0.2
0.1
0
-1000 0 1000
0.00016 0.42

POT1
0.16
0.08
0
-1000 0 1000
0.00022 0.32

LRWD1
0.2
0.1
0
-1000 0 1000
0.0075 0.49

AMACR
0.16
0.08
0
-1000 0 1000
0.0049 0.43

FSBP
0.16
0.08
0
-1000 0 1000
0.0017 0.39

CUL4B
0.2
0.1
0
-1000 0 1000
0.00085 0.28

FAF1
0.1
0.05
0
-1000 0 1000
4.5e-05 0.21

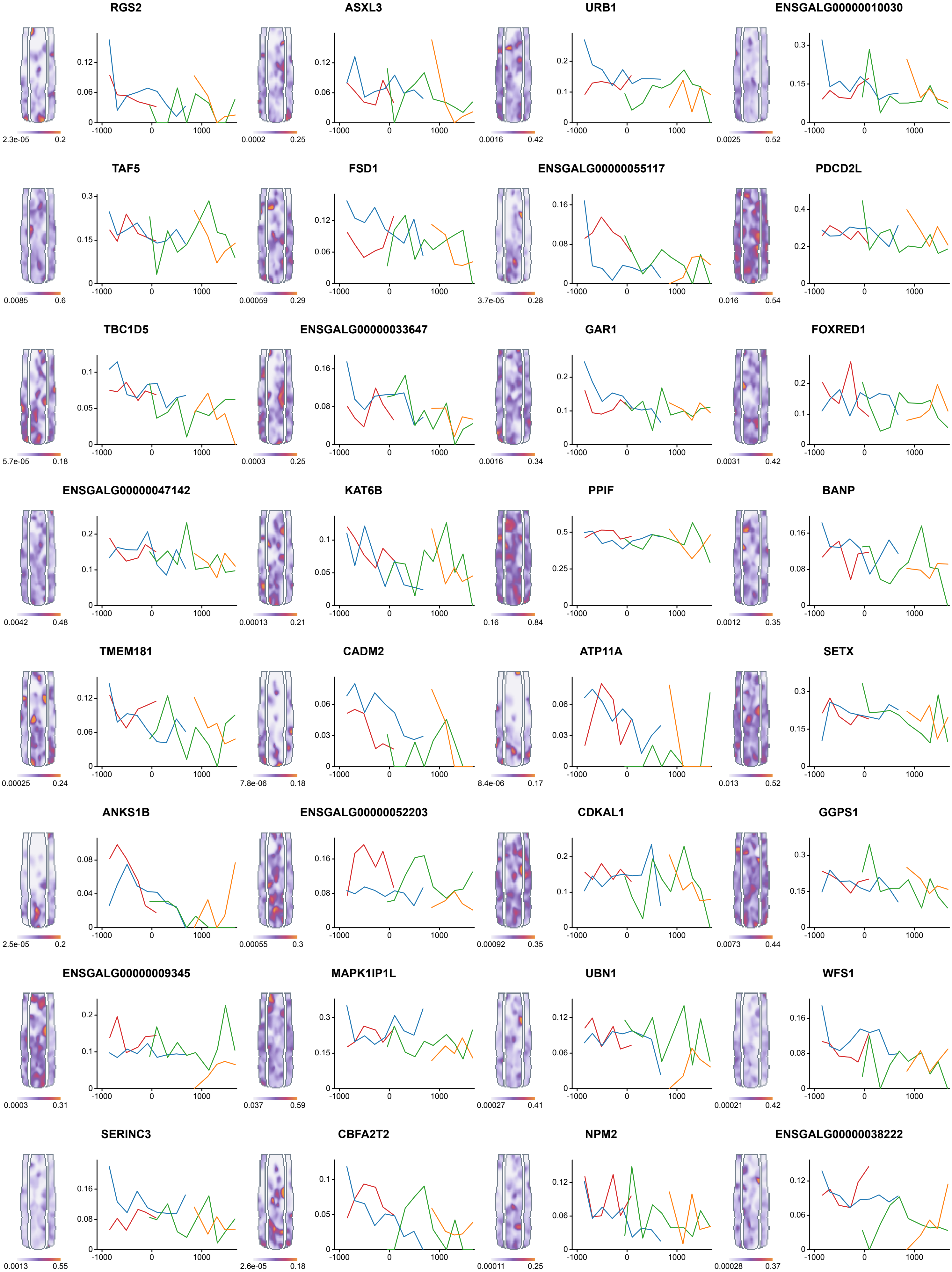

RGS2
0.12
0.06
0
-1000 0 1000
2.3e-05 0.2

ASXL3
0.12
0.06
0
-1000 0 1000
0.0002 0.25

URB1
0.2
0.1
0
-1000 0 1000
0.0016 0.42

ENSGALG00000010030
0.3
0.15
0
-1000 0 1000
0.0025 0.52

TAF5
0.3
0.15
0
-1000 0 1000
0.0085 0.6

FSD1
0.12
0.06
0
-1000 0 1000
0.00059 0.29

ENSGALG00000055117
0.16
0.08
0
-1000 0 1000
3.7e-05 0.28

PDCD2L
0.4
0.2
0
-1000 0 1000
0.016 0.54

TBC1D5
0.1
0.05
0
-1000 0 1000
5.7e-05 0.18

ENSGALG00000033647
0.16
0.08
0
-1000 0 1000
0.0003 0.25

GAR1
0.2
0.1
0
-1000 0 1000
0.0016 0.34

FOXRED1
0.2
0.1
0
-1000 0 1000
0.0031 0.42

ENSGALG00000047142
0.2
0.1
0
-1000 0 1000
0.0042 0.48

KAT6B
0.1
0.05
0
-1000 0 1000
0.00013 0.21

PPIF
0.5
0.25
0
-1000 0 1000
0.16 0.84

BANP
0.16
0.08
0
-1000 0 1000
0.0012 0.35

TMEM181
0.12
0.06
0
-1000 0 1000
0.00025 0.24

CADM2
0.06
0.03
0
-1000 0 1000
7.8e-06 0.18

ATP11A
0.06
0.03
0
-1000 0 1000
8.4e-06 0.17

SETX
0.3
0.15
0
-1000 0 1000
0.013 0.52

ANKS1B
0.08
0.04
0
-1000 0 1000
2.5e-05 0.2

ENSGALG00000052203
0.16
0.08
0
-1000 0 1000
0.00055 0.3

CDKAL1
0.2
0.1
0
-1000 0 1000
0.00092 0.35

GGPS1
0.3
0.15
0
-1000 0 1000
0.0073 0.44

ENSGALG00000009345
0.2
0.1
0
-1000 0 1000
0.0003 0.31

MAPK1IP1L
0.3
0.15
0
-1000 0 1000
0.037 0.59

UBN1
0.12
0.06
0
-1000 0 1000
0.00027 0.41

WFS1
0.16
0.08
0
-1000 0 1000
0.00021 0.42

SERINC3
0.16
0.08
0
-1000 0 1000
0.0013 0.55

CBFA2T2
0.1
0.05
0
-1000 0 1000
2.6e-05 0.18

NPM2
0.12
0.06
0
-1000 0 1000
0.00011 0.25

ENSGALG00000038222
0.12
0.06
0
-1000 0 1000
0.00028 0.37

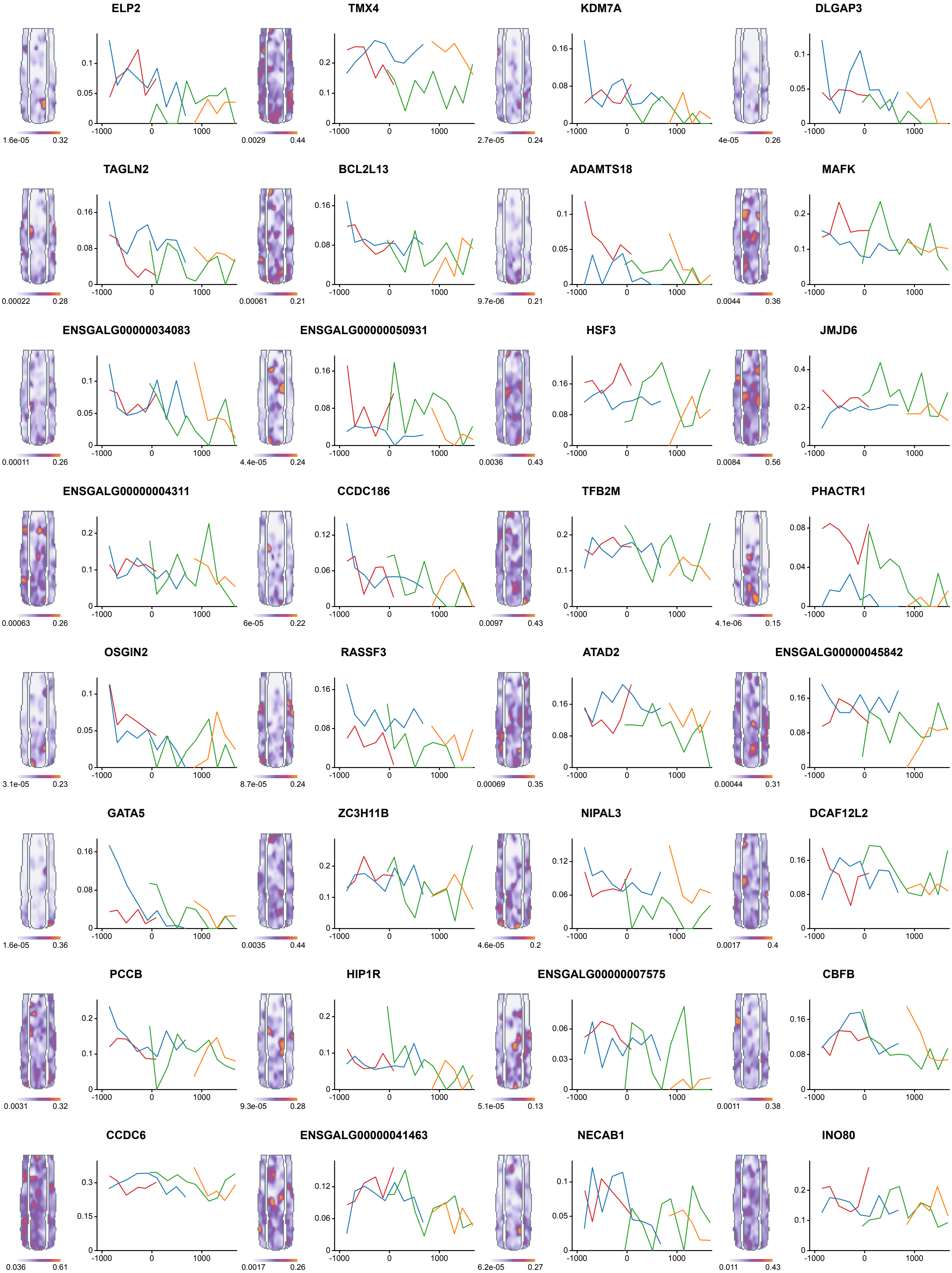

ELP2
0.1
0.05
0
-1000 0 1000
1.6e-05 0.32

TMX4
0.2
0.1
0
-1000 0 1000
0.0029 0.44

KDM7A
0.16
0.08
0
-1000 0 1000
2.7e-05 0.24

DLGAP3
0.1
0.05
0
-1000 0 1000
4e-05 0.26

TAGLN2
0.16
0.08
0
-1000 0 1000
0.00022 0.28

BCL2L13
0.16
0.08
0
-1000 0 1000
0.00061 0.21

ADAMTS18
0.1
0.05
0
-1000 0 1000
9.7e-06 0.21

MAFK
0.2
0.1
0
-1000 0 1000
0.0044 0.36

ENSGALG00000034083
0.1
0.05
0
-1000 0 1000
0.00011 0.26

ENSGALG00000050931
0.16
0.08
0
-1000 0 1000
4.4e-05 0.24

HSF3
0.16
0.08
0
-1000 0 1000
0.0036 0.43

JMJD6
0.4
0.2
0
-1000 0 1000
0.0084 0.56

ENSGALG00000004311
0.2
0.1
0
-1000 0 1000
0.00063 0.26

CCDC186
0.12
0.06
0
-1000 0 1000
6e-05 0.22

TFB2M
0.2
0.1
0
-1000 0 1000
0.0097 0.43

PHACTR1
0.08
0.04
0
-1000 0 1000
4.1e-06 0.15

OSGIN2
0.1
0.05
0
-1000 0 1000
3.1e-05 0.23

RASSF3
0.16
0.08
0
-1000 0 1000
8.7e-05 0.24

ATAD2
0.16
0.08
0
-1000 0 1000
0.00069 0.35

ENSGALG00000045842
0.16
0.08
0
-1000 0 1000
0.00044 0.31

GATA5
0.16
0.08
0
-1000 0 1000
1.6e-05 0.36

ZC3H11B
0.2
0.1
0
-1000 0 1000
0.0035 0.44

NIPAL3
0.12
0.06
0
-1000 0 1000
4.6e-05 0.2

DCAF12L2
0.16
0.08
0
-1000 0 1000
0.0017 0.4

PCCB
0.2
0.1
0
-1000 0 1000
0.0031 0.32

HIP1R
0.2
0.1
0
-1000 0 1000
9.3e-05 0.28

ENSGALG00000007575
0.06
0.03
0
-1000 0 1000
5.1e-05 0.13

CBFB
0.16
0.08
0
-1000 0 1000
0.0011 0.38

CCDC6
0.3
0.15
0
-1000 0 1000
0.036 0.61

ENSGALG00000041463
0.12
0.06
0
-1000 0 1000
0.0017 0.26

NECAB1
0.1
0.05
0
-1000 0 1000
6.2e-05 0.27

INO80
0.2
0.1
0
-1000 0 1000
0.011 0.43

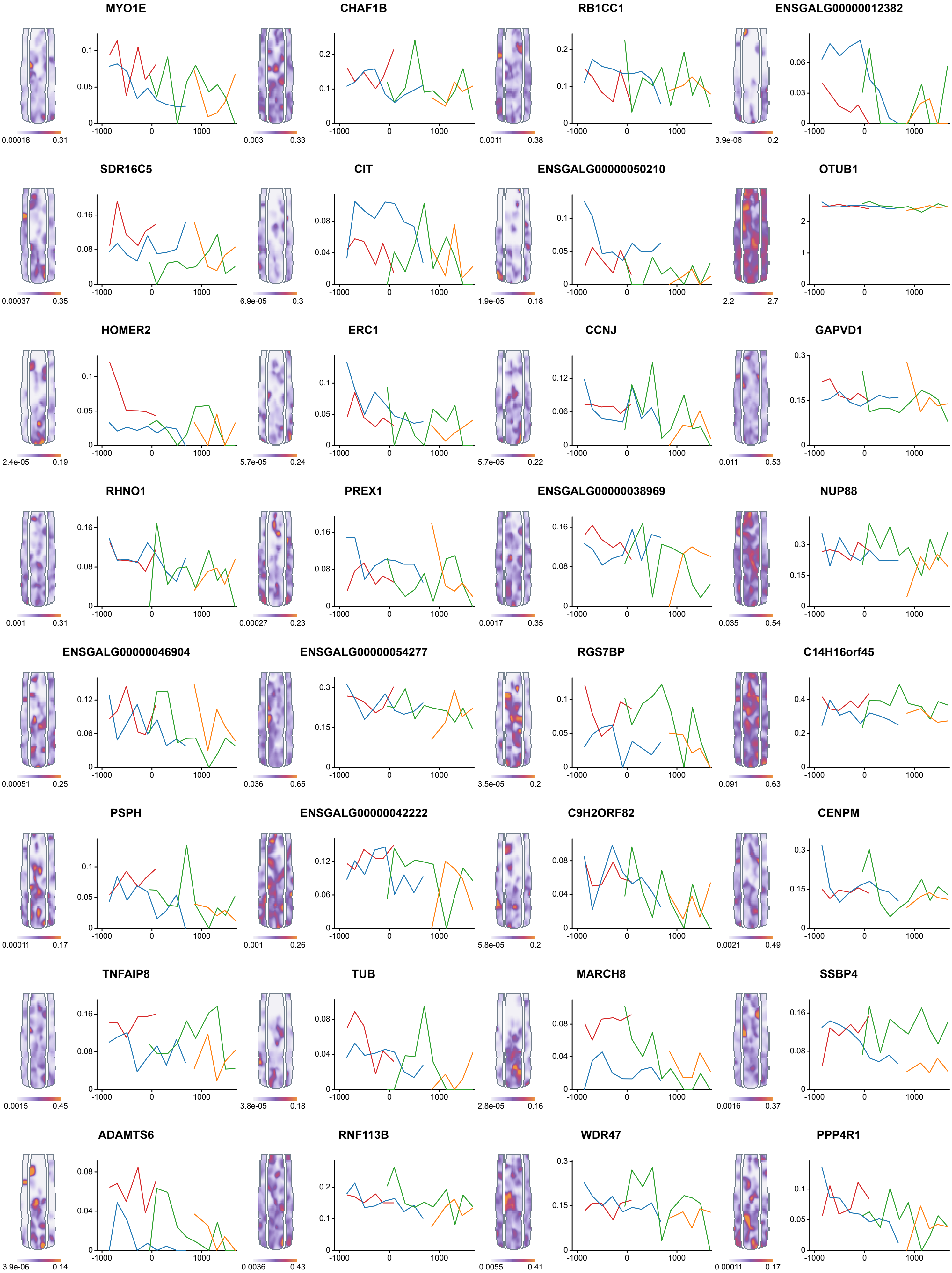


MYO1E
0.1
0.05
0
-1000 0 1000
0.00018 0.31

CHAF1B
0.2
0.1
0
-1000 0 1000
0.003 0.33

RB1CC1
0.2
0.1
0
-1000 0 1000
0.0011 0.38

ENSGALG00000012382
0.06
0.03
0
-1000 0 1000
3.9e-06 0.2

SDR16C5
0.16
0.08
0
-1000 0 1000
0.00037 0.35

CIT
0.08
0.04
0
-1000 0 1000
6.9e-05 0.3

ENSGALG00000050210
0.1
0.05
0
-1000 0 1000
1.9e-05 0.18

OTUB1
2
1
0
-1000 0 1000
2.2 2.7

HOMER2
0.1
0.05
0
-1000 0 1000
2.4e-05 0.19

ERC1
0.1
0.05
0
-1000 0 1000
5.7e-05 0.24

CCNJ
0.12
0.06
0
-1000 0 1000
5.7e-05 0.22

GAPVD1
0.3
0.15
0
-1000 0 1000
0.011 0.53

RHNO1
0.16
0.08
0
-1000 0 1000
0.001 0.31

PREX1
0.16
0.08
0
-1000 0 1000
0.00027 0.23

ENSGALG00000038969
0.16
0.08
0
-1000 0 1000
0.0017 0.35

NUP88
0.3
0.15
0
-1000 0 1000
0.035 0.54

ENSGALG00000046904
0.12
0.06
0
-1000 0 1000
0.00051 0.25

ENSGALG00000054277
0.3
0.15
0
-1000 0 1000
0.036 0.65

RGS7BP
0.1
0.05
0
-1000 0 1000
3.5e-05 0.2

C14H16orf45
0.4
0.2
0
-1000 0 1000
0.091 0.63

PSPH
0.1
0.05
0
-1000 0 1000
0.00011 0.17

ENSGALG00000042222
0.12
0.06
0
-1000 0 1000
0.001 0.26

C9H2ORF82
0.08
0.04
0
-1000 0 1000
5.8e-05 0.2

CENPM
0.3
0.15
0
-1000 0 1000
0.0021 0.49

TNFAIP8
0.16
0.08
0
-1000 0 1000
0.0015 0.45

TUB
0.08
0.04
0
-1000 0 1000
3.8e-05 0.18

MARCH8
0.08
0.04
0
-1000 0 1000
2.8e-05 0.16

SSBP4
0.16
0.08
0
-1000 0 1000
0.0016 0.37

ADAMTS6
0.08
0.04
0
-1000 0 1000
3.9e-06 0.14

RNF113B
0.2
0.1
0
-1000 0 1000
0.0036 0.43

WDR47
0.3
0.15
0
-1000 0 1000
0.0055 0.41

PPP4R1
0.1
0.05
0
-1000 0 1000
0.00011 0.17

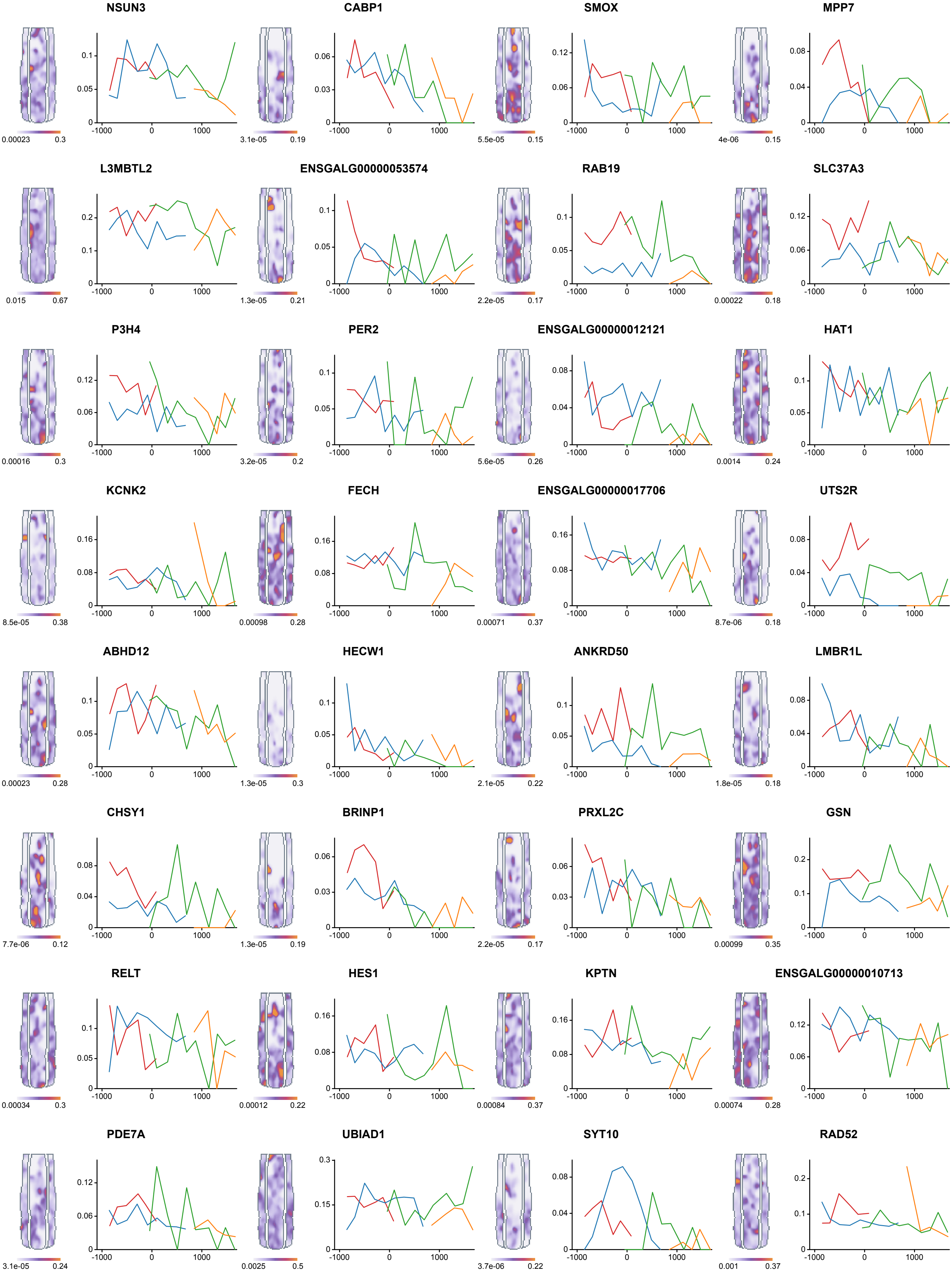

NSUN3
0.1
0.05
0
-1000 0 1000
0.00023 0.3
CABP1
0.06
0.03
0
-1000 0 1000
3.1e-05 0.19
SMOX
0.12
0.06
0
-1000 0 1000
5.5e-05 0.15
MPP7
0.08
0.04
0
-1000 0 1000
4e-06 0.15
L3MBTL2
0.2
0.1
0
-1000 0 1000
0.015 0.67
ENSGALG00000053574
0.1
0.05
0
-1000 0 1000
1.3e-05 0.21
RAB19
0.1
0.05
0
-1000 0 1000
2.2e-05 0.17
SLC37A3
0.12
0.06
0
-1000 0 1000
0.00022 0.18
P3H4
0.12
0.06
0
-1000 0 1000
0.00016 0.3
PER2
0.1
0.05
0
-1000 0 1000
3.2e-05 0.2
ENSGALG00000012121
0.08
0.04
0
-1000 0 1000
5.6e-05 0.26
HAT1
0.1
0.05
0
-1000 0 1000
0.0014 0.24
KCNK2
0.16
0.08
0
-1000 0 1000
8.5e-05 0.38
FECH
0.16
0.08
0
-1000 0 1000
0.00098 0.28
ENSGALG00000017706
0.16
0.08
0
-1000 0 1000
0.00071 0.37
UTS2R
0.08
0.04
0
-1000 0 1000
8.7e-06 0.18
ABHD12
0.1
0.05
0
-1000 0 1000
0.00023 0.28
HECW1
0.1
0.05
0
-1000 0 1000
1.3e-05 0.3
ANKRD50
0.1
0.05
0
-1000 0 1000
2.1e-05 0.22
LMBR1L
0.08
0.04
0
-1000 0 1000
1.8e-05 0.18
CHSY1
0.08
0.04
0
-1000 0 1000
7.7e-06 0.12
BRINP1
0.06
0.03
0
-1000 0 1000
1.3e-05 0.19
PRXL2C
0.06
0.03
0
-1000 0 1000
2.2e-05 0.17
GSN
0.2
0.1
0
-1000 0 1000
0.00099 0.35
RELT
0.1
0.05
0
-1000 0 1000
0.00034 0.3
HES1
0.16
0.08
0
-1000 0 1000
0.00012 0.22
KPTN
0.16
0.08
0
-1000 0 1000
0.00084 0.37
ENSGALG00000010713
0.12
0.06
0
-1000 0 1000
0.00074 0.28
PDE7A
0.12
0.06
0
-1000 0 1000
3.1e-05 0.24
UBIAD1
0.3
0.15
0
-1000 0 1000
0.0025 0.5
SYT10
0.08
0.04
0
-1000 0 1000
3.7e-06 0.22
RAD52
0.2
0.1
0
-1000 0 1000
0.001 0.37

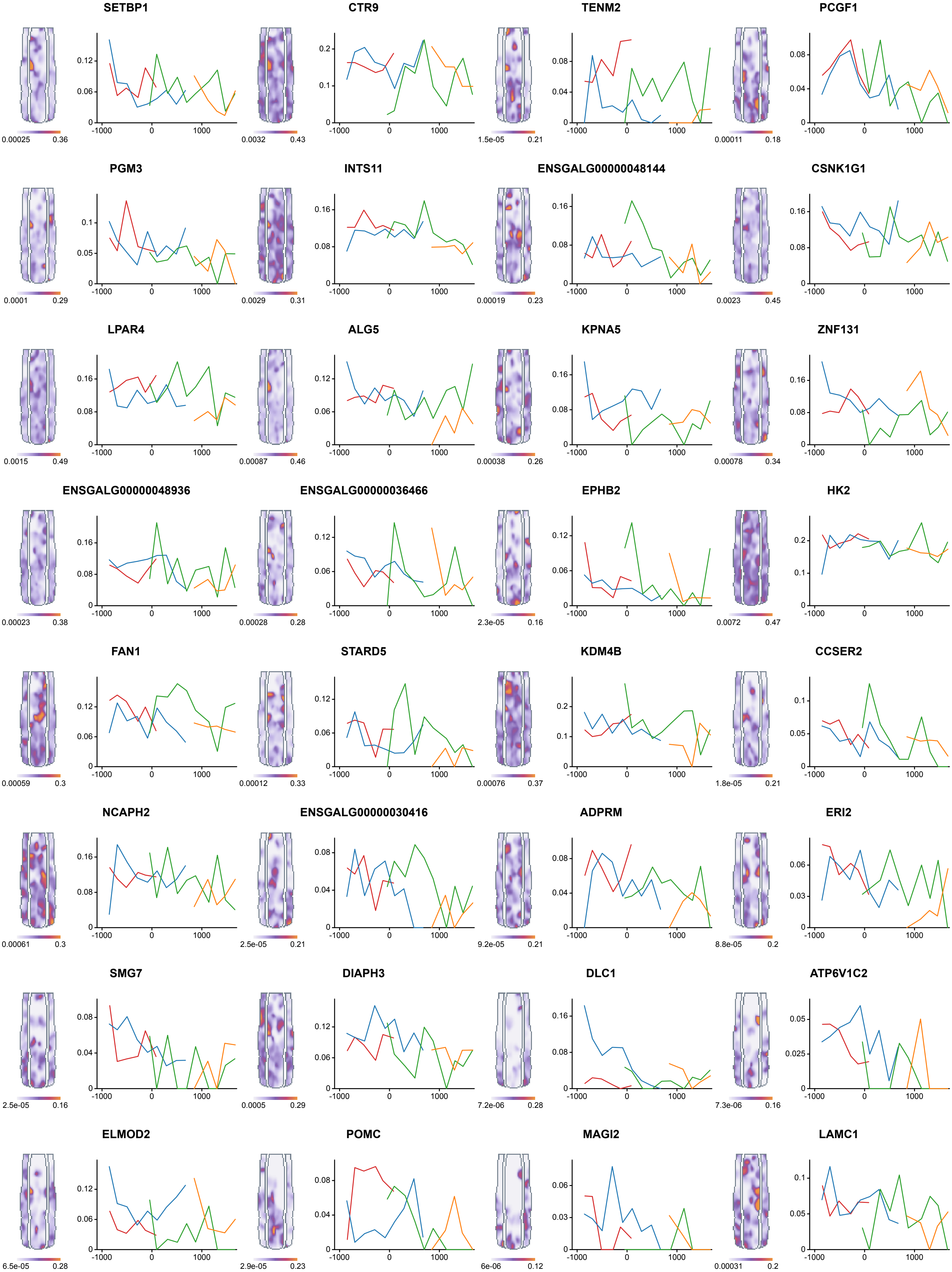

SETBP1
0.12
0.06
0
-1000 0 1000
0.00025 0.36

CTR9
0.2
0.1
0
-1000 0 1000
0.0032 0.43

TENM2
0.08
0.04
0
-1000 0 1000
1.5e-05 0.21

PCGF1
0.08
0.04
0
-1000 0 1000
0.00011 0.18

PGM3
0.1
0.05
0
-1000 0 1000
0.0001 0.29

INTS11
0.16
0.08
0
-1000 0 1000
0.0029 0.31

ENSGALG00000048144
0.16
0.08
0
-1000 0 1000
0.00019 0.23

CSNK1G1
0.16
0.08
0
-1000 0 1000
0.0023 0.45

LPAR4
0.16
0.08
0
-1000 0 1000
0.0015 0.49

ALG5
0.12
0.06
0
-1000 0 1000
0.00087 0.46

KPNA5
0.16
0.08
0
-1000 0 1000
0.00038 0.26

ZNF131
0.16
0.08
0
-1000 0 1000
0.00078 0.34

ENSGALG00000048936
0.16
0.08
0
-1000 0 1000
0.00023 0.38

ENSGALG00000036466
0.12
0.06
0
-1000 0 1000
0.00028 0.28

EPHB2
0.12
0.06
0
-1000 0 1000
2.3e-05 0.16

HK2
0.2
0.1
0
-1000 0 1000
0.0072 0.47

FAN1
0.12
0.06
0
-1000 0 1000
0.00059 0.3

STARD5
0.12
0.06
0
-1000 0 1000
0.00012 0.33

KDM4B
0.2
0.1
0
-1000 0 1000
0.00076 0.37

CCSER2
0.1
0.05
0
-1000 0 1000
1.8e-05 0.21

NCAPH2
0.16
0.08
0
-1000 0 1000
0.00061 0.3

ENSGALG00000030416
0.08
0.04
0
-1000 0 1000
2.5e-05 0.21

ADPRM
0.08
0.04
0
-1000 0 1000
9.2e-05 0.21

ERI2
0.06
0.03
0
-1000 0 1000
8.8e-05 0.2

SMG7
0.08
0.04
0
-1000 0 1000
2.5e-05 0.16

DIAPH3
0.12
0.06
0
-1000 0 1000
0.0005 0.29

DLC1
0.16
0.08
0
-1000 0 1000
7.2e-06 0.28

ATP6V1C2
0.05
0.025
0
-1000 0 1000
7.3e-06 0.16

ELMOD2
0.12
0.06
0
-1000 0 1000
6.5e-05 0.28

POMC
0.08
0.04
0
-1000 0 1000
2.9e-05 0.23

MAGI2
0.06
0.03
0
-1000 0 1000
6e-06 0.12

LAMC1
0.1
0.05
0
-1000 0 1000
0.00031 0.2

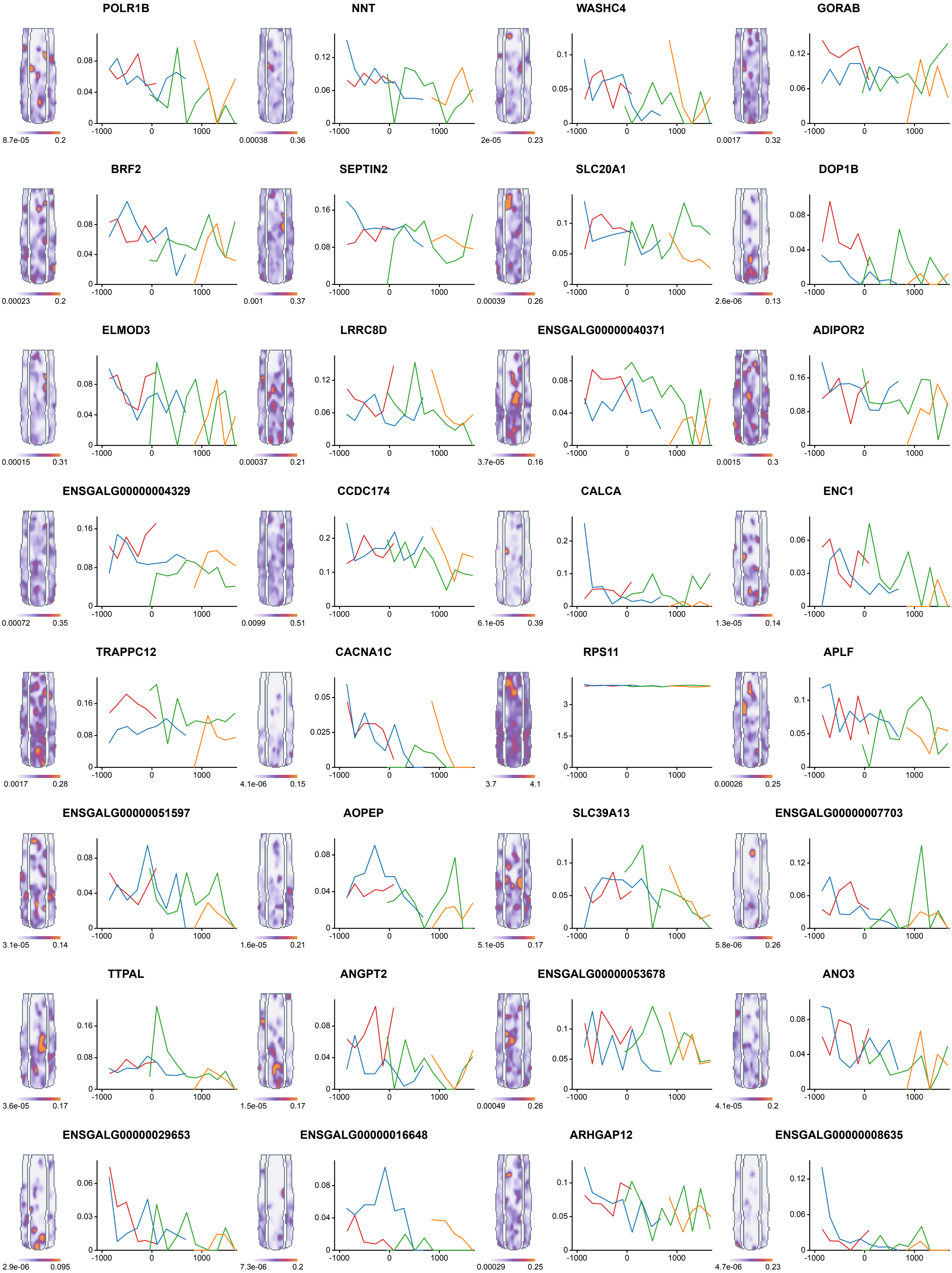

POLR1B
0.08
0.04
0
-1000 0 1000
8.7e-05 0.2
NNT
0.12
0.06
0
-1000 0 1000
0.00038 0.36
WASHC4
0.1
0.05
0
-1000 0 1000
2e-05 0.23
GORAB
0.12
0.06
0
-1000 0 1000
0.0017 0.32
BRF2
0.08
0.04
0
-1000 0 1000
0.00023 0.2
SEPTIN2
0.16
0.08
0
-1000 0 1000
0.001 0.37
SLC20A1
0.1
0.05
0
-1000 0 1000
0.00039 0.26
DOP1B
0.08
0.04
0
-1000 0 1000
2.6e-06 0.13
ELMOD3
0.08
0.04
0
-1000 0 1000
0.00015 0.31
LRRC8D
0.12
0.06
0
-1000 0 1000
0.00037 0.21
ENSGALG00000040371
0.08
0.04
0
-1000 0 1000
3.7e-05 0.16
ADIPOR2
0.16
0.08
0
-1000 0 1000
0.0015 0.3
ENSGALG00000004329
0.16
0.08
0
-1000 0 1000
0.00072 0.35
CCDC174
0.2
0.1
0
-1000 0 1000
0.0099 0.51
CALCA
0.2
0.1
0
-1000 0 1000
6.1e-05 0.39
ENC1
0.06
0.03
0
-1000 0 1000
1.3e-05 0.14
TRAPPC12
0.16
0.08
0
-1000 0 1000
0.0017 0.28
CACNA1C
0.05
0.025
0
-1000 0 1000
4.1e-06 0.15
RPS11
3
1.5
0
-1000 0 1000
3.7 4.1
APLF
0.1
0.05
0
-1000 0 1000
0.00026 0.25
ENSGALG00000051597
0.08
0.04
0
-1000 0 1000
3.1e-05 0.14
AOPEP
0.08
0.04
0
-1000 0 1000
1.6e-05 0.21
SLC39A13
0.1
0.05
0
-1000 0 1000
5.1e-05 0.17
ENSGALG00000007703
0.12
0.06
0
-1000 0 1000
5.8e-06 0.26
TTPAL
0.16
0.08
0
-1000 0 1000
3.6e-05 0.17
ANGPT2
0.08
0.04
0
-1000 0 1000
1.5e-05 0.17
ENSGALG00000053678
0.1
0.05
0
-1000 0 1000
0.00049 0.26
ANO3
0.08
0.04
0
-1000 0 1000
4.1e-05 0.2
ENSGALG00000029653
0.06
0.03
0
-1000 0 1000
2.9e-06 0.095
ENSGALG00000016648
0.08
0.04
0
-1000 0 1000
7.3e-06 0.2
ARHGAP12
0.1
0.05
0
-1000 0 1000
0.00029 0.25
ENSGALG00000008635
0.12
0.06
0
-1000 0 1000
4.7e-06 0.23

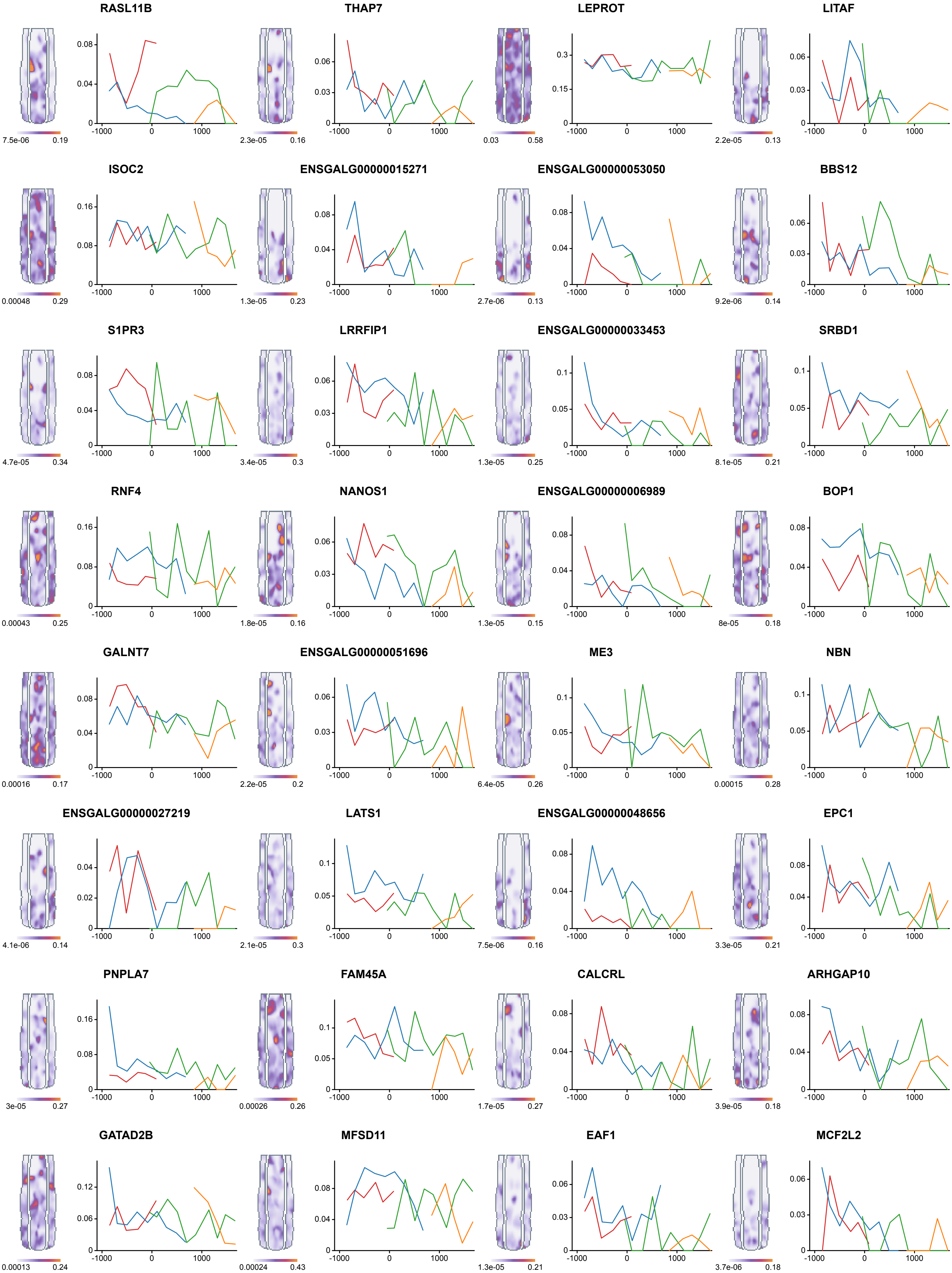


RASL11B
0.08
0.04
0
-1000 0 1000
7.5e-06 0.19

THAP7
0.06
0.03
0
-1000 0 1000
2.3e-05 0.16

LEPROT
0.3
0.15
0
-1000 0 1000
0.03 0.58

LITAF
0.06
0.03
0
-1000 0 1000
2.2e-05 0.13

ISOC2
0.16
0.08
0
-1000 0 1000
0.00048 0.29

ENSGALG00000015271
0.08
0.04
0
-1000 0 1000
1.3e-05 0.23

ENSGALG00000053050
0.08
0.04
0
-1000 0 1000
2.7e-06 0.13

BBS12
0.06
0.03
0
-1000 0 1000
9.2e-06 0.14

S1PR3
0.08
0.04
0
-1000 0 1000
4.7e-05 0.34

LRRFIP1
0.06
0.03
0
-1000 0 1000
3.4e-05 0.3

ENSGALG00000033453
0.1
0.05
0
-1000 0 1000
1.3e-05 0.25

SRBD1
0.1
0.05
0
-1000 0 1000
8.1e-05 0.21

RNF4
0.16
0.08
0
-1000 0 1000
0.00043 0.25

NANOS1
0.06
0.03
0
-1000 0 1000
1.8e-05 0.16

ENSGALG00000006989
0.08
0.04
0
-1000 0 1000
1.3e-05 0.15

BOP1
0.08
0.04
0
-1000 0 1000
8e-05 0.18

GALNT7
0.08
0.04
0
-1000 0 1000
0.00016 0.17

ENSGALG00000051696
0.06
0.03
0
-1000 0 1000
2.2e-05 0.2

ME3
0.1
0.05
0
-1000 0 1000
6.4e-05 0.26

NBN
0.1
0.05
0
-1000 0 1000
0.00015 0.28

ENSGALG00000027219
0.04
0.02
0
-1000 0 1000
4.1e-06 0.14

LATS1
0.1
0.05
0
-1000 0 1000
2.1e-05 0.3

ENSGALG00000048656
0.08
0.04
0
-1000 0 1000
7.5e-06 0.16

EPC1
0.08
0.04
0
-1000 0 1000
3.3e-05 0.21

PNPLA7
0.16
0.08
0
-1000 0 1000
3e-05 0.27

FAM45A
0.1
0.05
0
-1000 0 1000
0.00026 0.26

CALCRL
0.08
0.04
0
-1000 0 1000
1.7e-05 0.27

ARHGAP10
0.08
0.04
0
-1000 0 1000
3.9e-05 0.18

GATAD2B
0.12
0.06
0
-1000 0 1000
0.00013 0.24

MFSD11
0.08
0.04
0
-1000 0 1000
0.00024 0.43

EAF1
0.06
0.03
0
-1000 0 1000
1.3e-05 0.21

MCF2L2
0.06
0.03
0
-1000 0 1000
3.7e-06 0.18

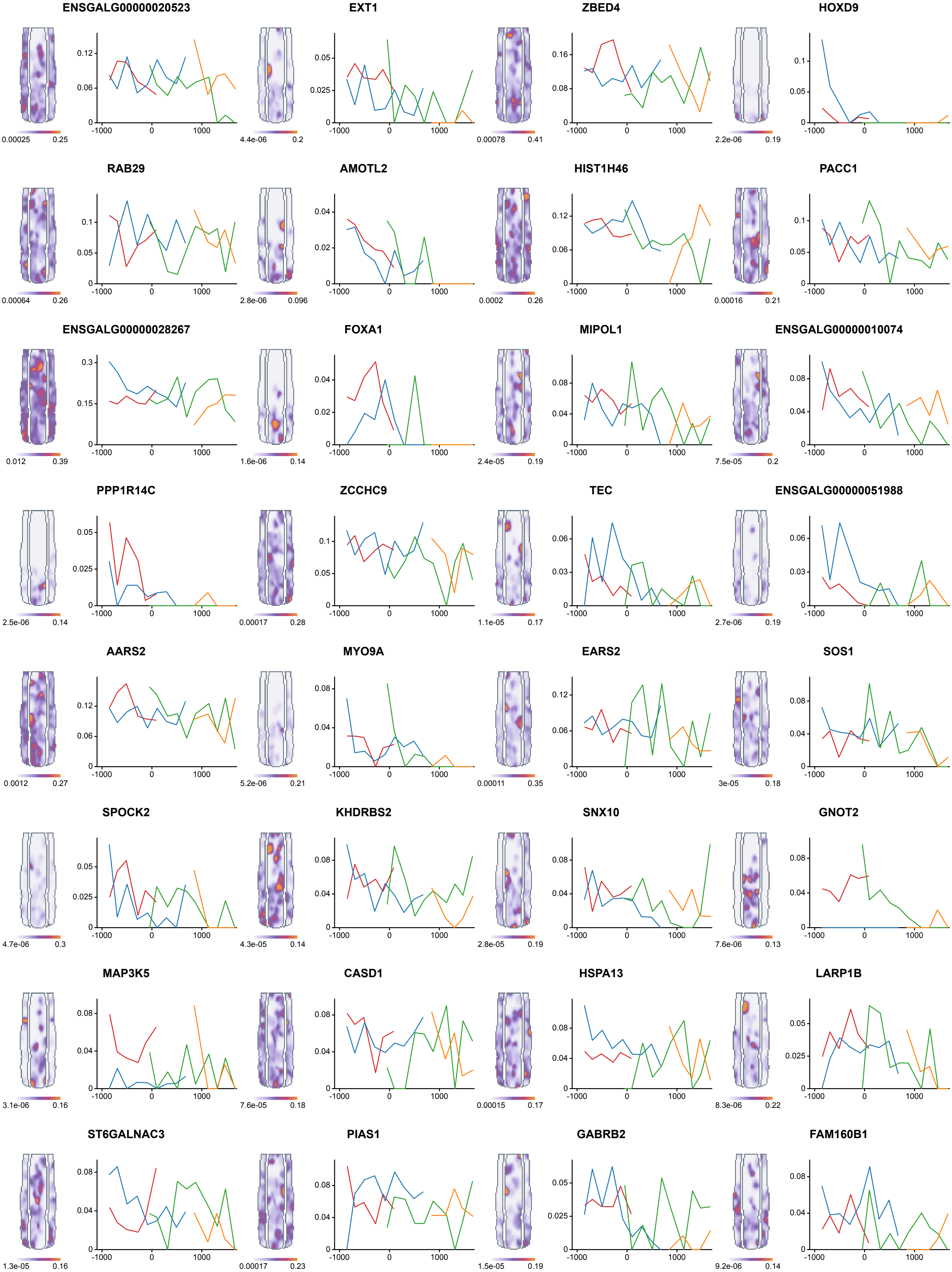

ENSGALG00000020523
0.12
0.06
0
-1000 0 1000
0.00025 0.25

EXT1
0.05
0.025
0
-1000 0 1000
4.4e-06 0.2

ZBED4
0.16
0.08
0
-1000 0 1000
0.00078 0.41

HOXD9
0.1
0.05
0
-1000 0 1000
2.2e-06 0.19

RAB29
0.1
0.05
0
-1000 0 1000
0.00064 0.26

AMOTL2
0.04
0.02
0
-1000 0 1000
2.8e-06 0.096

HIST1H46
0.12
0.06
0
-1000 0 1000
0.0002 0.26

PACC1
0.1
0.05
0
-1000 0 1000
0.00016 0.21

ENSGALG00000028267
0.3
0.15
0
-1000 0 1000
0.012 0.39

FOXA1
0.04
0.02
0
-1000 0 1000
1.6e-06 0.14

MIPOL1
0.08
0.04
0
-1000 0 1000
2.4e-05 0.19

ENSGALG00000010074
0.08
0.04
0
-1000 0 1000
7.5e-05 0.2

PPP1R14C
0.05
0.025
0
-1000 0 1000
2.5e-06 0.14

ZCCHC9
0.1
0.05
0
-1000 0 1000
0.00017 0.28

TEC
0.06
0.03
0
-1000 0 1000
1.1e-05 0.17

ENSGALG00000051988
0.06
0.03
0
-1000 0 1000
2.7e-06 0.19

AARS2
0.12
0.06
0
-1000 0 1000
0.0012 0.27

MYO9A
0.08
0.04
0
-1000 0 1000
5.2e-06 0.21

EARS2
0.12
0.06
0
-1000 0 1000
0.00011 0.35

SOS1
0.08
0.04
0
-1000 0 1000
3e-05 0.18

SPOCK2
0.05
0.025
0
-1000 0 1000
4.7e-06 0.3

KHDRBS2
0.08
0.04
0
-1000 0 1000
4.3e-05 0.14

SNX10
0.08
0.04
0
-1000 0 1000
2.8e-05 0.19

GNOT2
0.08
0.04
0
-1000 0 1000
7.6e-06 0.13

MAP3K5
0.08
0.04
0
-1000 0 1000
3.1e-06 0.16

CASD1
0.08
0.04
0
-1000 0 1000
7.6e-05 0.18

HSPA13
0.08
0.04
0
-1000 0 1000
0.00015 0.17

LARP1B
0.05
0.025
0
-1000 0 1000
8.3e-06 0.22

ST6GALNAC3
0.08
0.04
0
-1000 0 1000
1.3e-05 0.16

PIAS1
0.08
0.04
0
-1000 0 1000
0.00017 0.23

GABRB2
0.05
0.025
0
-1000 0 1000
1.5e-05 0.19

FAM160B1
0.08
0.04
0
-1000 0 1000
9.2e-06 0.14

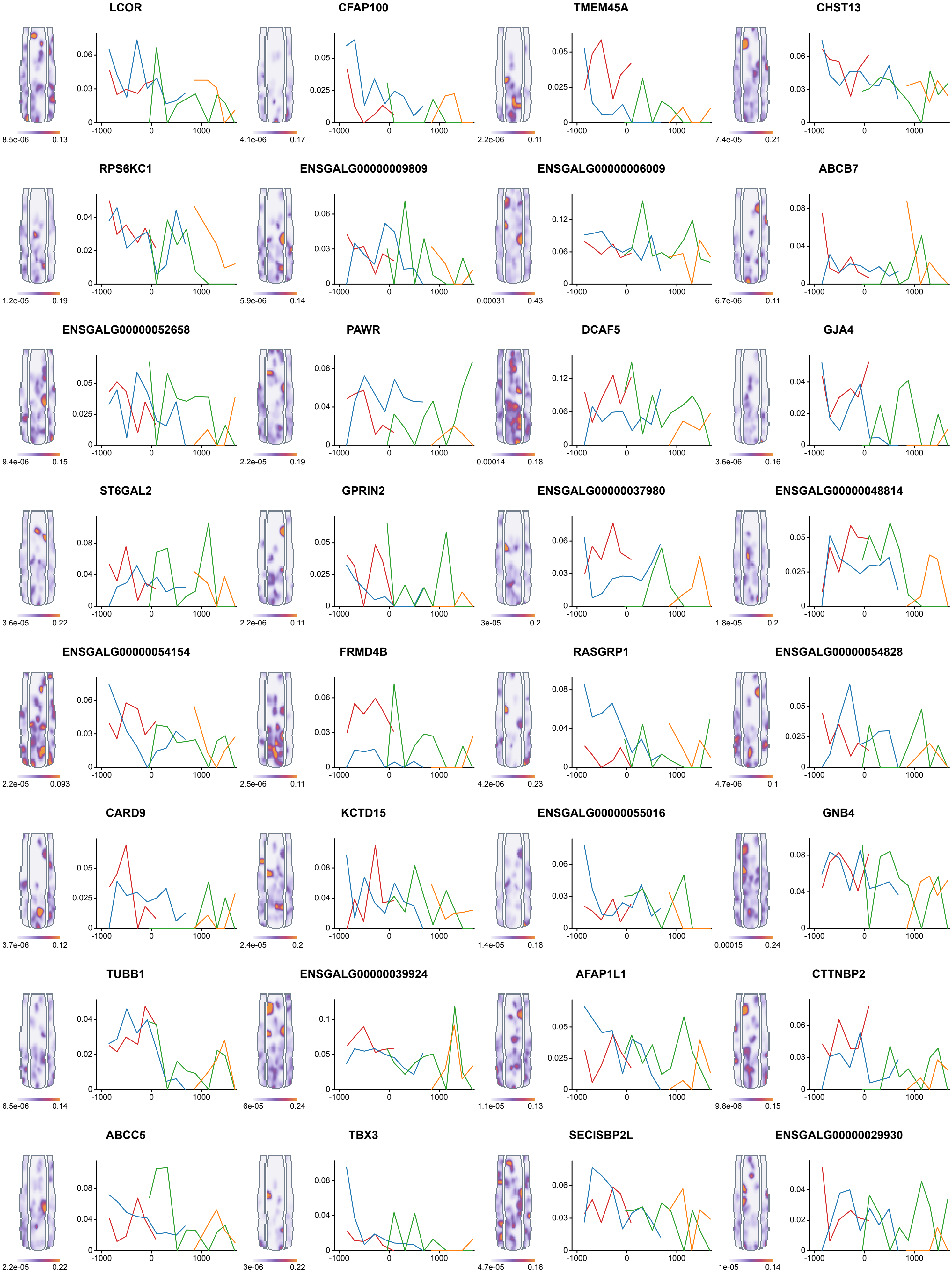

LCOR
0.06 0.03 0
-1000 0 1000
8.5e-06 0.13

CFAP100
0.05 0.025 0
-1000 0 1000
4.1e-06 0.17

TMEM45A
0.05 0.025 0
-1000 0 1000
2.2e-06 0.11

CHST13
0.06 0.03 0
-1000 0 1000
7.4e-05 0.21

RPS6KC1
0.04 0.02 0
-1000 0 1000
1.2e-05 0.19

ENSGALG00000009809
0.06 0.03 0
-1000 0 1000
5.9e-06 0.14

ENSGALG00000006009
0.12 0.06 0
-1000 0 1000
0.00031 0.43

ABCB7
0.08 0.04 0
-1000 0 1000
6.7e-06 0.11

ENSGALG00000052658
0.05 0.025 0
-1000 0 1000
9.4e-06 0.15

PAWR
0.08 0.04 0
-1000 0 1000
2.2e-05 0.19

DCAF5
0.12 0.06 0
-1000 0 1000
0.00014 0.18

GJA4
0.04 0.02 0
-1000 0 1000
3.6e-06 0.16

ST6GAL2
0.08 0.04 0
-1000 0 1000
3.6e-05 0.22

GPRIN2
0.05 0.025 0
-1000 0 1000
2.2e-06 0.11

ENSGALG00000037980
0.06 0.03 0
-1000 0 1000
3e-05 0.2

ENSGALG00000048814
0.05 0.025 0
-1000 0 1000
1.8e-05 0.2

ENSGALG00000054154
0.06 0.03 0
-1000 0 1000
2.2e-05 0.093

FRMD4B
0.06 0.03 0
-1000 0 1000
2.5e-06 0.11

RASGRP1
0.08 0.04 0
-1000 0 1000
4.2e-06 0.23

ENSGALG00000054828
0.05 0.025 0
-1000 0 1000
4.7e-06 0.1

CARD9
0.05 0.025 0
-1000 0 1000
3.7e-06 0.12

KCTD15
0.08 0.04 0
-1000 0 1000
2.4e-05 0.2

ENSGALG00000055016
0.06 0.03 0
-1000 0 1000
1.4e-05 0.18

GNB4
0.08 0.04 0
-1000 0 1000
0.00015 0.24

TUBB1
0.04 0.02 0
-1000 0 1000
6.5e-06 0.14

ENSGALG00000039924
0.1 0.05 0
-1000 0 1000
6e-05 0.24

AFAP1L1
0.05 0.025 0
-1000 0 1000
1.1e-05 0.13

CTTNBP2
0.06 0.03 0
-1000 0 1000
9.8e-06 0.15

ABCC5
0.08 0.04 0
-1000 0 1000
2.2e-05 0.22

TBX3
0.08 0.04 0
-1000 0 1000
3e-06 0.22

SECISBP2L
0.06 0.03 0
-1000 0 1000
4.7e-05 0.16

ENSGALG00000029930
0.04 0.02 0
-1000 0 1000
1e-05 0.14

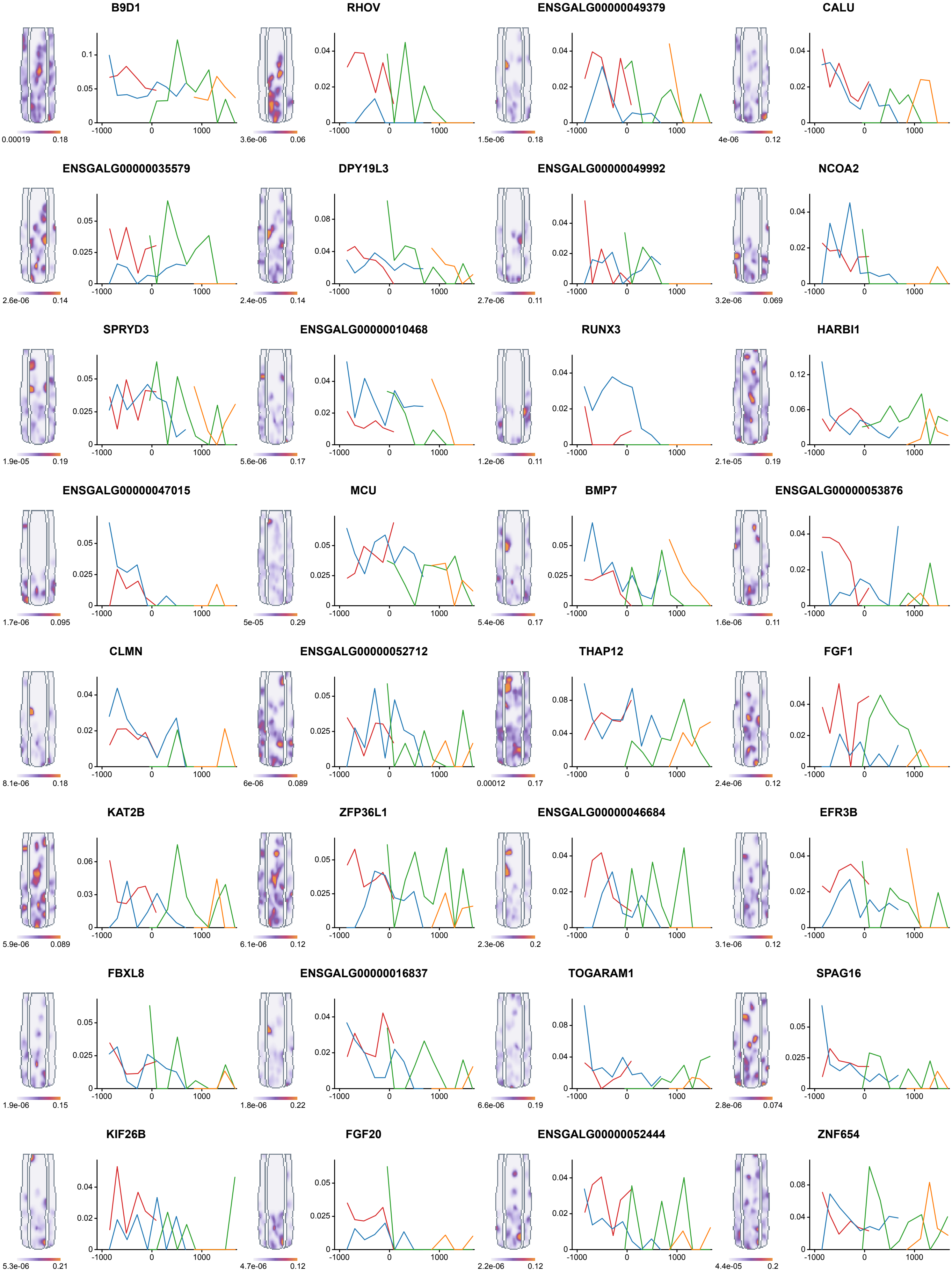

B9D1
0.1 0.05 0
-1000 0 1000
0.00019 0.18
RHOV
0.04 0.02 0
-1000 0 1000
3.6e-06 0.06
ENSGALG00000049379
0.04 0.02 0
-1000 0 1000
1.5e-06 0.18
CALU
0.04 0.02 0
-1000 0 1000
4e-06 0.12
ENSGALG00000035579
0.05 0.025 0
-1000 0 1000
2.6e-06 0.14
DPY19L3
0.08 0.04 0
-1000 0 1000
2.4e-05 0.14
ENSGALG00000049992
0.04 0.02 0
-1000 0 1000
2.7e-06 0.11
NCOA2
0.04 0.02 0
-1000 0 1000
3.2e-06 0.069
SPRYD3
0.05 0.025 0
-1000 0 1000
1.9e-05 0.19
ENSGALG00000010468
0.04 0.02 0
-1000 0 1000
5.6e-06 0.17
RUNX3
0.04 0.02 0
-1000 0 1000
1.2e-06 0.11
HARBI1
0.12 0.06 0
-1000 0 1000
2.1e-05 0.19
ENSGALG00000047015
0.05 0.025 0
-1000 0 1000
1.7e-06 0.095
MCU
0.05 0.025 0
-1000 0 1000
5e-05 0.29
BMP7
0.05 0.025 0
-1000 0 1000
5.4e-06 0.17
ENSGALG00000053876
0.04 0.02 0
-1000 0 1000
1.6e-06 0.11
CLMN
0.04 0.02 0
-1000 0 1000
8.1e-06 0.18
ENSGALG00000052712
0.05 0.025 0
-1000 0 1000
6e-06 0.089
THAP12
0.08 0.04 0
-1000 0 1000
0.00012 0.17
FGF1
0.04 0.02 0
-1000 0 1000
2.4e-06 0.12
KAT2B
0.06 0.03 0
-1000 0 1000
5.9e-06 0.089
ZFP36L1
0.05 0.025 0
-1000 0 1000
6.1e-06 0.12
ENSGALG00000046684
0.04 0.02 0
-1000 0 1000
2.3e-06 0.2
EFR3B
0.04 0.02 0
-1000 0 1000
3.1e-06 0.12
FBXL8
0.05 0.025 0
-1000 0 1000
1.9e-06 0.15
ENSGALG00000016837
0.04 0.02 0
-1000 0 1000
1.8e-06 0.22
TOGARAM1
0.08 0.04 0
-1000 0 1000
6.6e-06 0.19
SPAG16
0.05 0.025 0
-1000 0 1000
2.8e-06 0.074
KIF26B
0.04 0.02 0
-1000 0 1000
5.3e-06 0.21
FGF20
0.05 0.025 0
-1000 0 1000
4.7e-06 0.12
ENSGALG00000052444
0.04 0.02 0
-1000 0 1000
2.2e-06 0.12
ZNF654
0.08 0.04 0
-1000 0 1000
4.4e-05 0.2

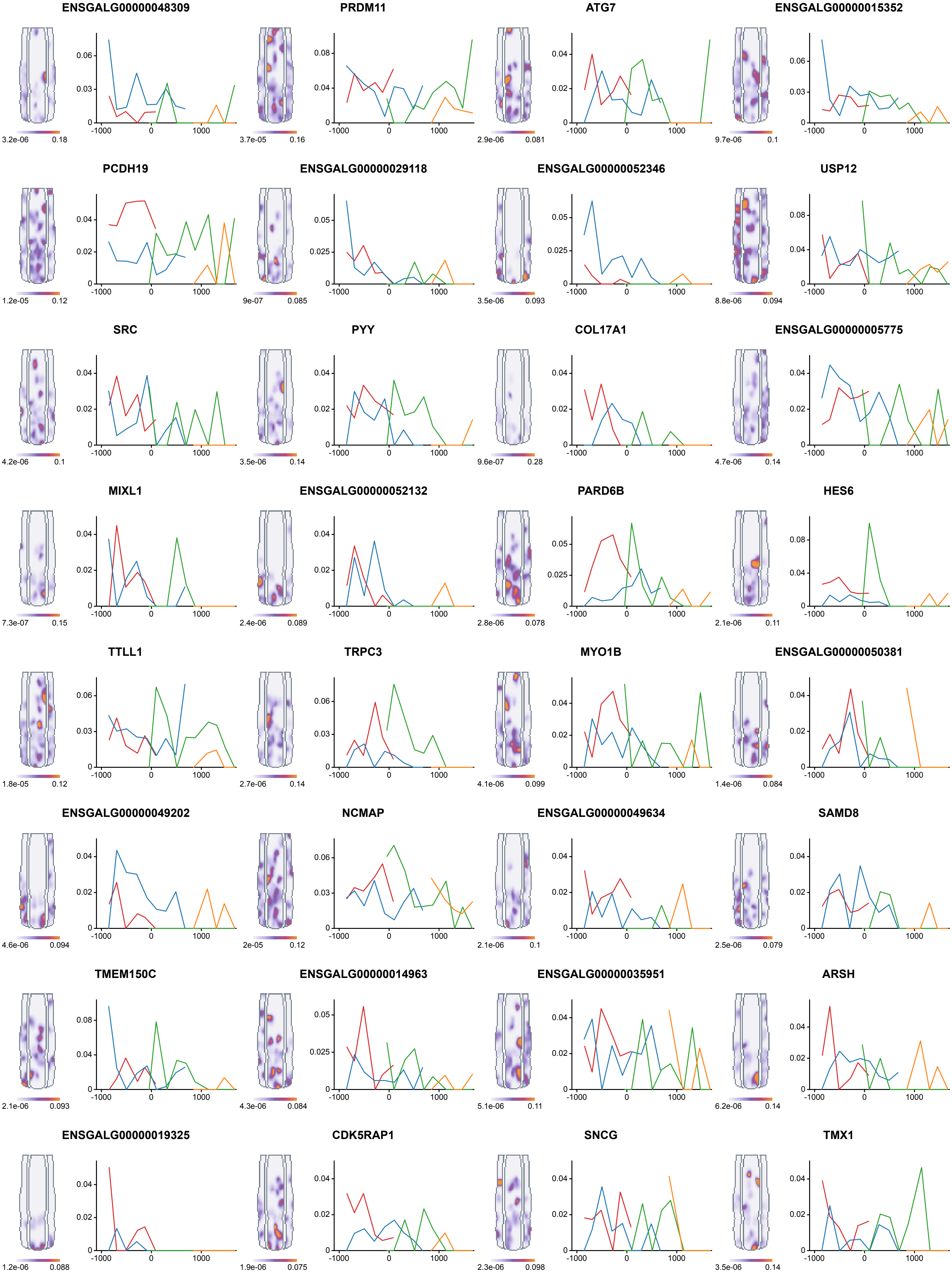

ENSGALG00000048309
0.06
0.03
0
-1000 0 1000
3.2e-06 0.18

PRDM11
0.08
0.04
0
-1000 0 1000
3.7e-05 0.16

ATG7
0.04
0.02
0
-1000 0 1000
2.9e-06 0.081

ENSGALG00000015352
0.06
0.03
0
-1000 0 1000
9.7e-06 0.1

PCDH19
0.04
0.02
0
-1000 0 1000
1.2e-05 0.12

ENSGALG00000029118
0.05
0.025
0
-1000 0 1000
9e-07 0.085

ENSGALG00000052346
0.05
0.025
0
-1000 0 1000
3.5e-06 0.093

USP12
0.08
0.04
0
-1000 0 1000
8.8e-06 0.094

SRC
0.04
0.02
0
-1000 0 1000
4.2e-06 0.1

PYY
0.04
0.02
0
-1000 0 1000
3.5e-06 0.14

COL17A1
0.04
0.02
0
-1000 0 1000
9.6e-07 0.28

ENSGALG00000005775
0.04
0.02
0
-1000 0 1000
4.7e-06 0.14

MIXL1
0.04
0.02
0
-1000 0 1000
7.3e-07 0.15

ENSGALG00000052132
0.04
0.02
0
-1000 0 1000
2.4e-06 0.089

PARD6B
0.05
0.025
0
-1000 0 1000
2.8e-06 0.078

HES6
0.08
0.04
0
-1000 0 1000
2.1e-06 0.11

TTLL1
0.06
0.03
0
-1000 0 1000
1.8e-05 0.12

TRPC3
0.06
0.03
0
-1000 0 1000
2.7e-06 0.14

MYO1B
0.04
0.02
0
-1000 0 1000
4.1e-06 0.099

ENSGALG00000050381
0.04
0.02
0
-1000 0 1000
1.4e-06 0.084

ENSGALG00000049202
0.04
0.02
0
-1000 0 1000
4.6e-06 0.094

NCMAP
0.06
0.03
0
-1000 0 1000
2e-05 0.12

ENSGALG00000049634
0.04
0.02
0
-1000 0 1000
2.1e-06 0.1

SAMD8
0.04
0.02
0
-1000 0 1000
2.5e-06 0.079

TMEM150C
0.08
0.04
0
-1000 0 1000
2.1e-06 0.093

ENSGALG00000014963
0.05
0.025
0
-1000 0 1000
4.3e-06 0.084

ENSGALG00000035951
0.04
0.02
0
-1000 0 1000
5.1e-06 0.11

ARSH
0.04
0.02
0
-1000 0 1000
6.2e-06 0.14

ENSGALG00000019325
0.04
0.02
0
-1000 0 1000
1.2e-06 0.088

CDK5RAP1
0.04
0.02
0
-1000 0 1000
1.9e-06 0.075

SNCG
0.04
0.02
0
-1000 0 1000
2.3e-06 0.098

TMX1
0.04
0.02
0
-1000 0 1000
3.5e-06 0.14

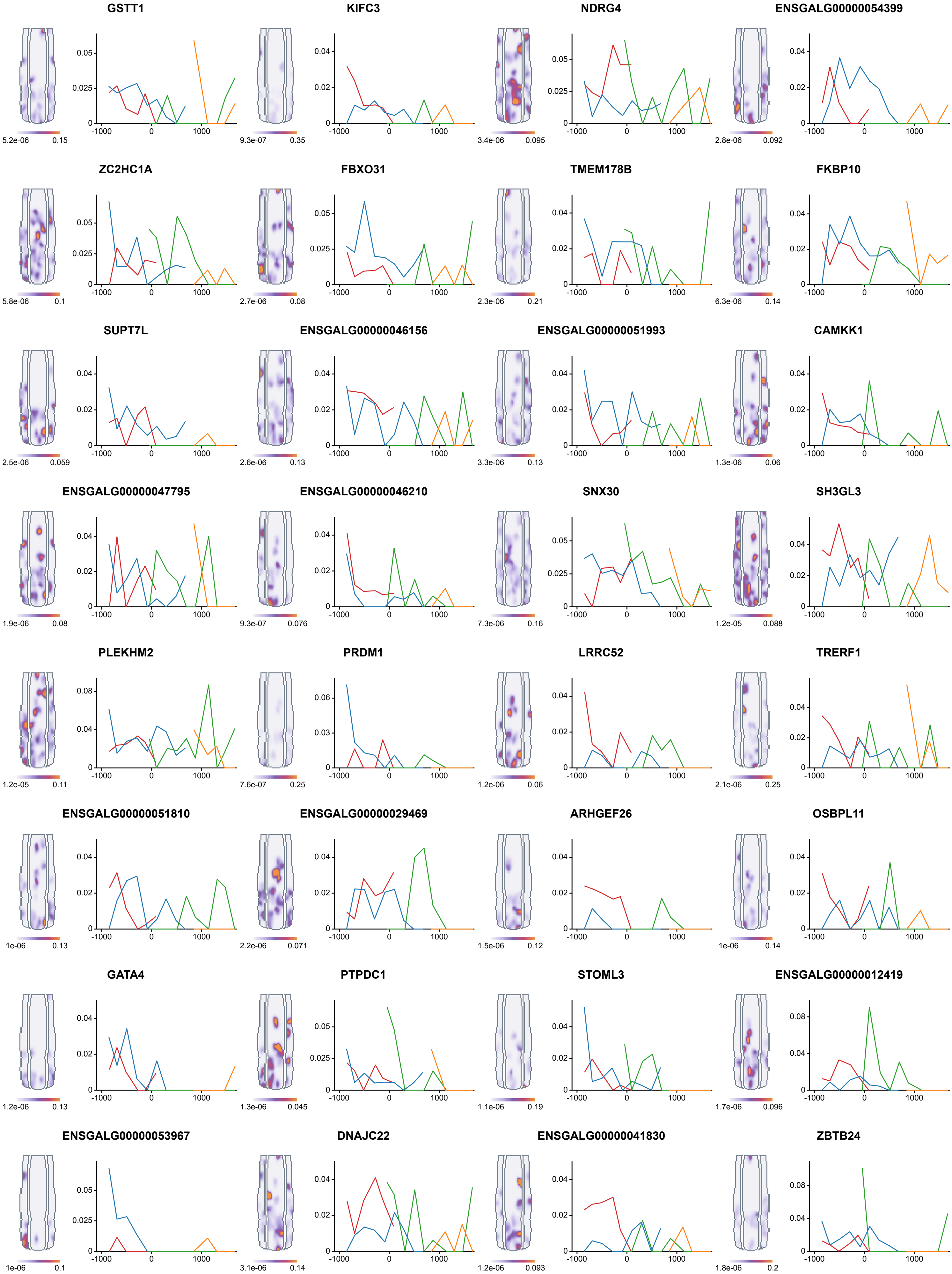

GSTT1
0.05
0.025
0
-1000 0 1000
5.2e-06 0.15

KIFC3
0.04
0.02
0
-1000 0 1000
9.3e-07 0.35

NDRG4
0.05
0.025
0
-1000 0 1000
3.4e-06 0.095

ENSGALG00000054399
0.04
0.02
0
-1000 0 1000
2.8e-06 0.092

ZC2HC1A
0.05
0.025
0
-1000 0 1000
5.8e-06 0.1

FBXO31
0.05
0.025
0
-1000 0 1000
2.7e-06 0.08

TMEM178B
0.04
0.02
0
-1000 0 1000
2.3e-06 0.21

FKBP10
0.04
0.02
0
-1000 0 1000
6.3e-06 0.14

SUPT7L
0.04
0.02
0
-1000 0 1000
2.5e-06 0.059

ENSGALG00000046156
0.04
0.02
0
-1000 0 1000
2.6e-06 0.13

ENSGALG00000051993
0.04
0.02
0
-1000 0 1000
3.3e-06 0.13

CAMKK1
0.04
0.02
0
-1000 0 1000
1.3e-06 0.06

ENSGALG00000047795
0.04
0.02
0
-1000 0 1000
1.9e-06 0.08

ENSGALG00000046210
0.04
0.02
0
-1000 0 1000
9.3e-07 0.076

SNX30
0.05
0.025
0
-1000 0 1000
7.3e-06 0.16

SH3GL3
0.04
0.02
0
-1000 0 1000
1.2e-05 0.088

PLEKHM2
0.08
0.04
0
-1000 0 1000
1.2e-05 0.11

PRDM1
0.06
0.03
0
-1000 0 1000
7.6e-07 0.25

LRRC52
0.04
0.02
0
-1000 0 1000
1.2e-06 0.06

TRERF1
0.04
0.02
0
-1000 0 1000
2.1e-06 0.25

ENSGALG00000051810
0.04
0.02
0
-1000 0 1000
1e-06 0.13

ENSGALG00000029469
0.04
0.02
0
-1000 0 1000
2.2e-06 0.071

ARHGEF26
0.04
0.02
0
-1000 0 1000
1.5e-06 0.12

OSBPL11
0.04
0.02
0
-1000 0 1000
1e-06 0.14

GATA4
0.04
0.02
0
-1000 0 1000
1.2e-06 0.13

PTPDC1
0.05
0.025
0
-1000 0 1000
1.3e-06 0.045

STOML3
0.04
0.02
0
-1000 0 1000
1.1e-06 0.19

ENSGALG00000012419
0.08
0.04
0
-1000 0 1000
1.7e-06 0.096

ENSGALG00000053967
0.05
0.025
0
-1000 0 1000
1e-06 0.1

DNAJC22
0.04
0.02
0
-1000 0 1000
3.1e-06 0.14

ENSGALG00000041830
0.04
0.02
0
-1000 0 1000
1.2e-06 0.093

ZBTB24
0.08
0.04
0
-1000 0 1000
1.8e-06 0.2

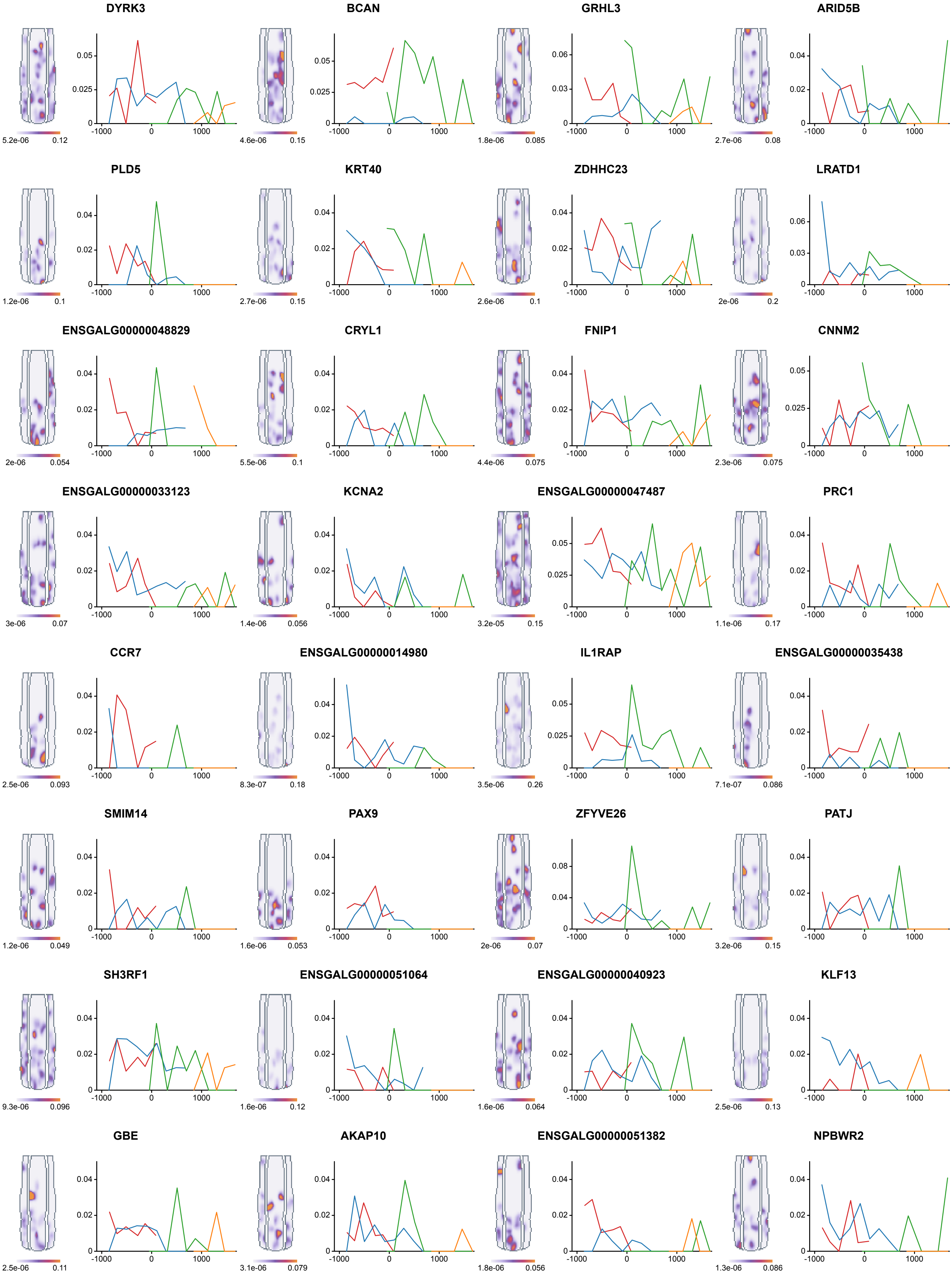

DYRK3
0.05
0.025
0
-1000 0 1000
5.2e-06 0.12

BCAN
0.05
0.025
0
-1000 0 1000
4.6e-06 0.15

GRHL3
0.06
0.03
0
-1000 0 1000
1.8e-06 0.085

ARID5B
0.04
0.02
0
-1000 0 1000
2.7e-06 0.08

PLD5
0.04
0.02
0
-1000 0 1000
1.2e-06 0.1

KRT40
0.04
0.02
0
-1000 0 1000
2.7e-06 0.15

ZDHHC23
0.04
0.02
0
-1000 0 1000
2.6e-06 0.1

LRATD1
0.06
0.03
0
-1000 0 1000
2e-06 0.2

ENSGALG00000048829
0.04
0.02
0
-1000 0 1000
2e-06 0.054

CRYL1
0.04
0.02
0
-1000 0 1000
5.5e-06 0.1

FNIP1
0.04
0.02
0
-1000 0 1000
4.4e-06 0.075

CNNM2
0.05
0.025
0
-1000 0 1000
2.3e-06 0.075

ENSGALG00000033123
0.04
0.02
0
-1000 0 1000
3e-06 0.07

KCNA2
0.04
0.02
0
-1000 0 1000
1.4e-06 0.056

ENSGALG00000047487
0.05
0.025
0
-1000 0 1000
3.2e-05 0.15

PRC1
0.04
0.02
0
-1000 0 1000
1.1e-06 0.17

CCR7
0.04
0.02
0
-1000 0 1000
2.5e-06 0.093

ENSGALG00000014980
0.04
0.02
0
-1000 0 1000
8.3e-07 0.18

IL1RAP
0.05
0.025
0
-1000 0 1000
3.5e-06 0.26

ENSGALG00000035438
0.04
0.02
0
-1000 0 1000
7.1e-07 0.086

SMIM14
0.04
0.02
0
-1000 0 1000
1.2e-06 0.049

PAX9
0.04
0.02
0
-1000 0 1000
1.6e-06 0.053

ZFYVE26
0.08
0.04
0
-1000 0 1000
2e-06 0.07

PATJ
0.04
0.02
0
-1000 0 1000
3.2e-06 0.15

SH3RF1
0.04
0.02
0
-1000 0 1000
9.3e-06 0.096

ENSGALG00000051064
0.04
0.02
0
-1000 0 1000
1.6e-06 0.12

ENSGALG00000040923
0.04
0.02
0
-1000 0 1000
1.6e-06 0.064

KLF13
0.04
0.02
0
-1000 0 1000
2.5e-06 0.13

GBE
0.04
0.02
0
-1000 0 1000
2.5e-06 0.11

AKAP10
0.04
0.02
0
-1000 0 1000
3.1e-06 0.079

ENSGALG00000051382
0.04
0.02
0
-1000 0 1000
1.8e-06 0.056

NPBWR2
0.04
0.02
0
-1000 0 1000
1.3e-06 0.086

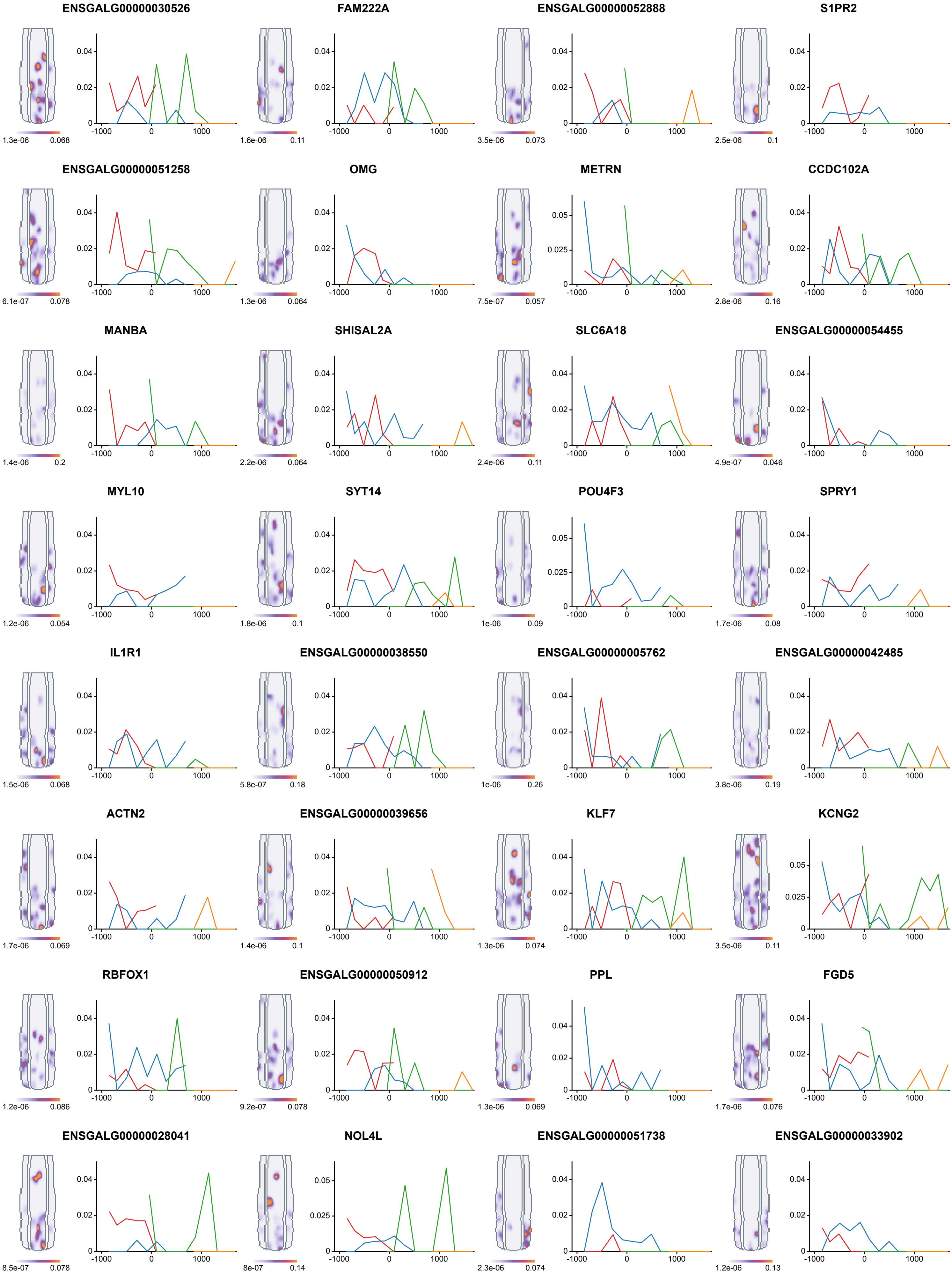


ENSGALG00000030526
0.04
0.02
0
-1000 0 1000
1.3e-06 0.068

FAM222A
0.04
0.02
0
-1000 0 1000
1.6e-06 0.11

ENSGALG00000052888
0.04
0.02
0
-1000 0 1000
3.5e-06 0.073

S1PR2
0.04
0.02
0
-1000 0 1000
2.5e-06 0.1

ENSGALG00000051258
0.04
0.02
0
-1000 0 1000
6.1e-07 0.078

OMG
0.04
0.02
0
-1000 0 1000
1.3e-06 0.064

METRN
0.05
0.025
0
-1000 0 1000
7.5e-07 0.057

CCDC102A
0.04
0.02
0
-1000 0 1000
2.8e-06 0.16

MANBA
0.04
0.02
0
-1000 0 1000
1.4e-06 0.2

SHISAL2A
0.04
0.02
0
-1000 0 1000
2.2e-06 0.064

SLC6A18
0.04
0.02
0
-1000 0 1000
2.4e-06 0.11

ENSGALG00000054455
0.04
0.02
0
-1000 0 1000
4.9e-07 0.046

MYL10
0.04
0.02
0
-1000 0 1000
1.2e-06 0.054

SYT14
0.04
0.02
0
-1000 0 1000
1.8e-06 0.1

POU4F3
0.05
0.025
0
-1000 0 1000
1e-06 0.09

SPRY1
0.04
0.02
0
-1000 0 1000
1.7e-06 0.08

IL1R1
0.04
0.02
0
-1000 0 1000
1.5e-06 0.068

ENSGALG00000038550
0.04
0.02
0
-1000 0 1000
5.8e-07 0.18

ENSGALG00000005762
0.04
0.02
0
-1000 0 1000
1e-06 0.26

ENSGALG00000042485
0.04
0.02
0
-1000 0 1000
3.8e-06 0.19

ACTN2
0.04
0.02
0
-1000 0 1000
1.7e-06 0.069

ENSGALG00000039656
0.04
0.02
0
-1000 0 1000
1.4e-06 0.1

KLF7
0.04
0.02
0
-1000 0 1000
1.3e-06 0.074

KCNG2
0.05
0.025
0
-1000 0 1000
3.5e-06 0.11

RBFOX1
0.04
0.02
0
-1000 0 1000
1.2e-06 0.086

ENSGALG00000050912
0.04
0.02
0
-1000 0 1000
9.2e-07 0.078

PPL
0.04
0.02
0
-1000 0 1000
1.3e-06 0.069

FGD5
0.04
0.02
0
-1000 0 1000
1.7e-06 0.076

ENSGALG00000028041
0.04
0.02
0
-1000 0 1000
8.5e-07 0.078

NOL4L
0.05
0.025
0
-1000 0 1000
8e-07 0.14

ENSGALG00000051738
0.04
0.02
0
-1000 0 1000
2.3e-06 0.074

ENSGALG00000033902
0.04
0.02
0
-1000 0 1000
1.2e-06 0.13

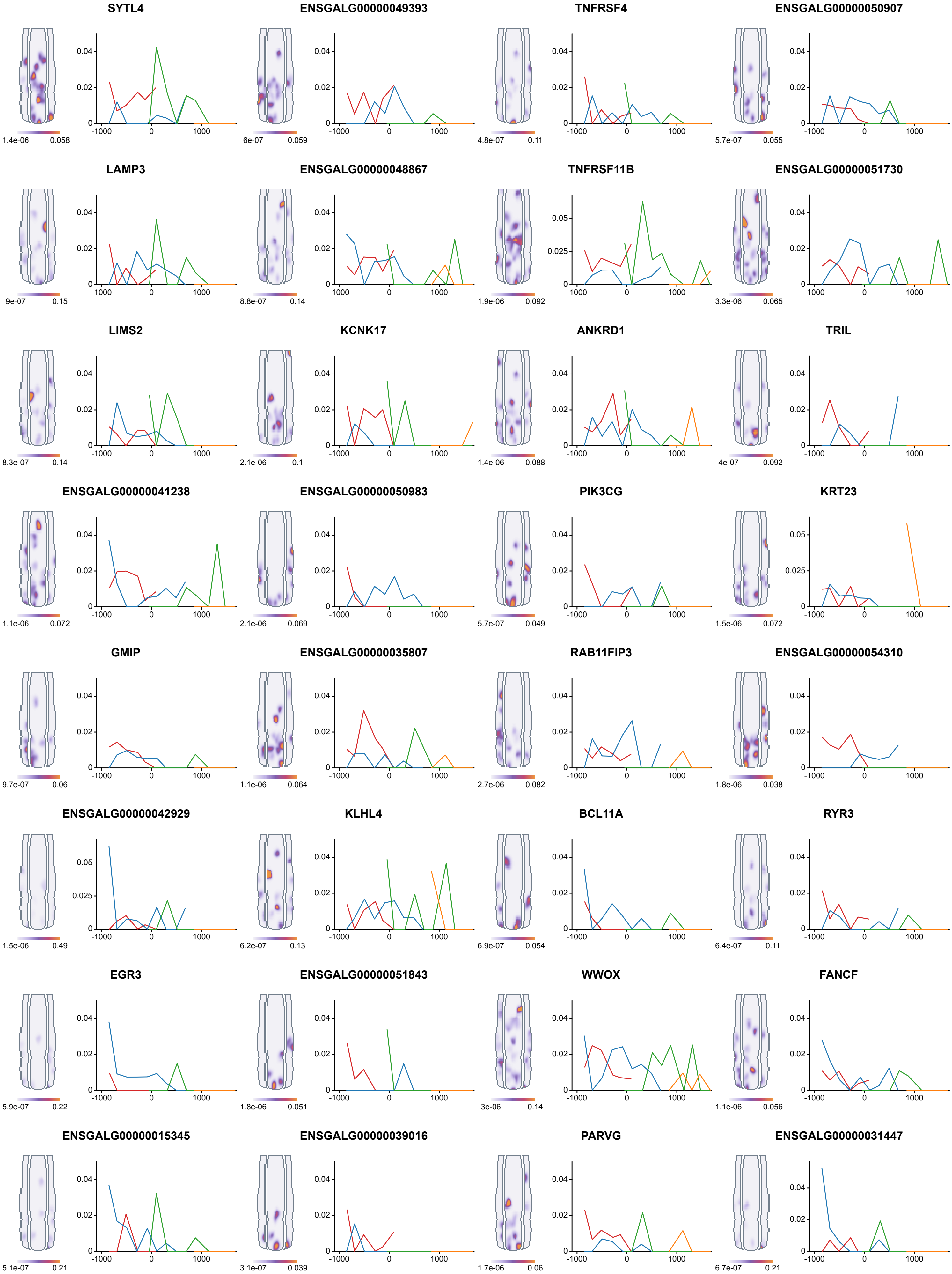

SYTL4
0.04
0.02
0
-1000 0 1000
1.4e-06 0.058
ENSGALG00000049393
0.04
0.02
0
-1000 0 1000
6e-07 0.059
TNFRSF4
0.04
0.02
0
-1000 0 1000
4.8e-07 0.11
ENSGALG00000050907
0.04
0.02
0
-1000 0 1000
5.7e-07 0.055
LAMP3
0.04
0.02
0
-1000 0 1000
9e-07 0.15
ENSGALG00000048867
0.04
0.02
0
-1000 0 1000
8.8e-07 0.14
TNFRSF11B
0.05
0.025
0
-1000 0 1000
1.9e-06 0.092
ENSGALG00000051730
0.04
0.02
0
-1000 0 1000
3.3e-06 0.065
LIMS2
0.04
0.02
0
-1000 0 1000
8.3e-07 0.14
KCNK17
0.04
0.02
0
-1000 0 1000
2.1e-06 0.1
ANKRD1
0.04
0.02
0
-1000 0 1000
1.4e-06 0.088
TRIL
0.04
0.02
0
-1000 0 1000
4e-07 0.092
ENSGALG00000041238
0.04
0.02
0
-1000 0 1000
1.1e-06 0.072
ENSGALG00000050983
0.04
0.02
0
-1000 0 1000
2.1e-06 0.069
PIK3CG
0.04
0.02
0
-1000 0 1000
5.7e-07 0.049
KRT23
0.05
0.025
0
-1000 0 1000
1.5e-06 0.072
GMIP
0.04
0.02
0
-1000 0 1000
9.7e-07 0.06
ENSGALG00000035807
0.04
0.02
0
-1000 0 1000
1.1e-06 0.064
RAB11FIP3
0.04
0.02
0
-1000 0 1000
2.7e-06 0.082
ENSGALG00000054310
0.04
0.02
0
-1000 0 1000
1.8e-06 0.038
ENSGALG00000042929
0.05
0.025
0
-1000 0 1000
1.5e-06 0.49
KLHL4
0.04
0.02
0
-1000 0 1000
6.2e-07 0.13
BCL11A
0.04
0.02
0
-1000 0 1000
6.9e-07 0.054
RYR3
0.04
0.02
0
-1000 0 1000
6.4e-07 0.11
EGR3
0.04
0.02
0
-1000 0 1000
5.9e-07 0.22
ENSGALG00000051843
0.04
0.02
0
-1000 0 1000
1.8e-06 0.051
WWOX
0.04
0.02
0
-1000 0 1000
3e-06 0.14
FANCF
0.04
0.02
0
-1000 0 1000
1.1e-06 0.056
ENSGALG00000015345
0.04
0.02
0
-1000 0 1000
5.1e-07 0.21
ENSGALG00000039016
0.04
0.02
0
-1000 0 1000
3.1e-07 0.039
PARVG
0.04
0.02
0
-1000 0 1000
1.7e-06 0.06
ENSGALG00000031447
0.04
0.02
0
-1000 0 1000
6.7e-07 0.21

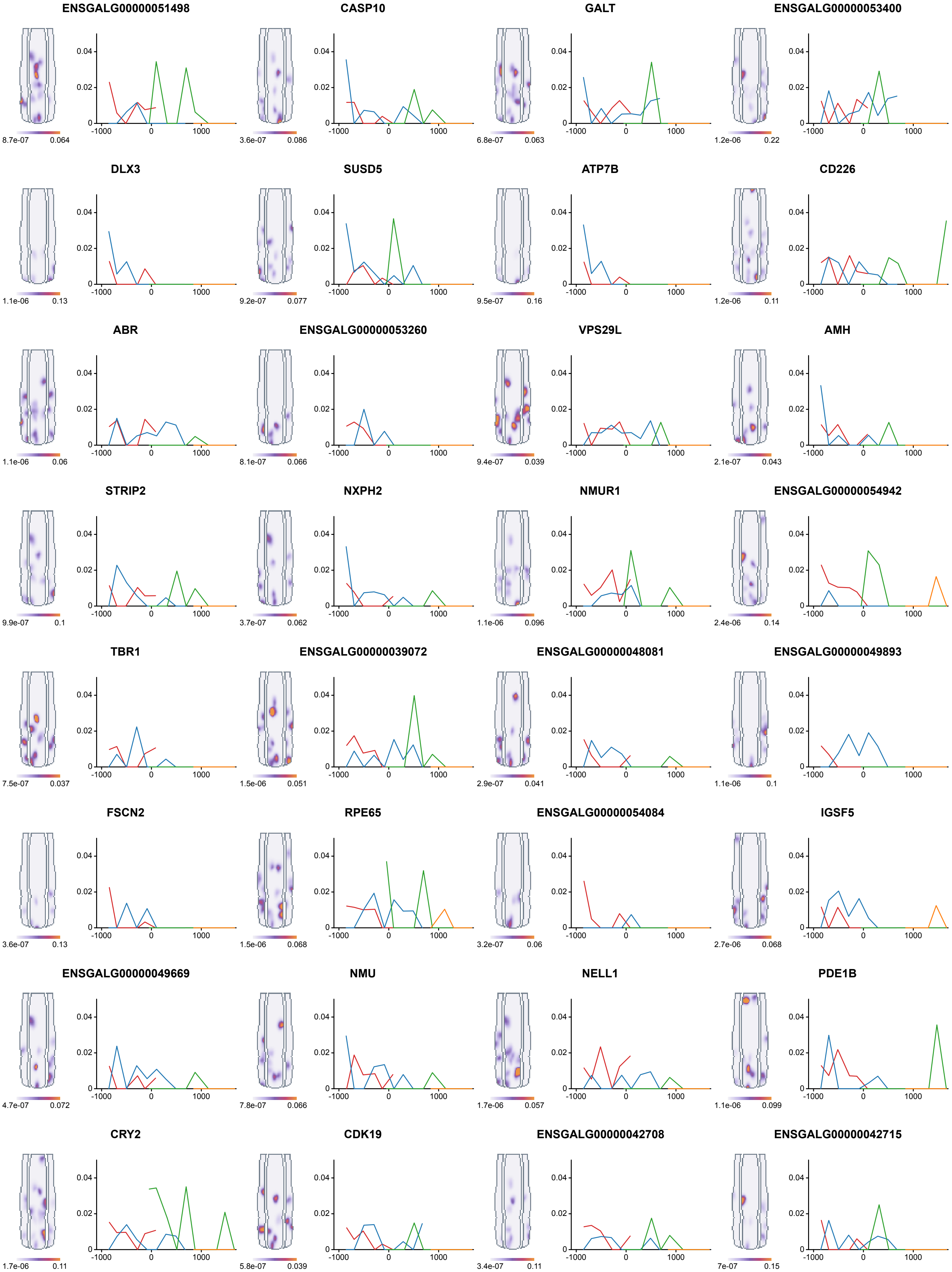

ENSGALG00000051498
0.04
0.02
0
-1000 0 1000
8.7e-07 0.064
CASP10
0.04
0.02
0
-1000 0 1000
3.6e-07 0.086
GALT
0.04
0.02
0
-1000 0 1000
6.8e-07 0.063
ENSGALG00000053400
0.04
0.02
0
-1000 0 1000
1.2e-06 0.22
DLX3
0.04
0.02
0
-1000 0 1000
1.1e-06 0.13
SUSD5
0.04
0.02
0
-1000 0 1000
9.2e-07 0.077
ATP7B
0.04
0.02
0
-1000 0 1000
9.5e-07 0.16
CD226
0.04
0.02
0
-1000 0 1000
1.2e-06 0.11
ABR
0.04
0.02
0
-1000 0 1000
1.1e-06 0.06
ENSGALG00000053260
0.04
0.02
0
-1000 0 1000
8.1e-07 0.066
VPS29L
0.04
0.02
0
-1000 0 1000
9.4e-07 0.039
AMH
0.04
0.02
0
-1000 0 1000
2.1e-07 0.043
STRIP2
0.04
0.02
0
-1000 0 1000
9.9e-07 0.1
NXPH2
0.04
0.02
0
-1000 0 1000
3.7e-07 0.062
NMUR1
0.04
0.02
0
-1000 0 1000
1.1e-06 0.096
ENSGALG00000054942
0.04
0.02
0
-1000 0 1000
2.4e-06 0.14
TBR1
0.04
0.02
0
-1000 0 1000
7.5e-07 0.037
ENSGALG00000039072
0.04
0.02
0
-1000 0 1000
1.5e-06 0.051
ENSGALG00000048081
0.04
0.02
0
-1000 0 1000
2.9e-07 0.041
ENSGALG00000049893
0.04
0.02
0
-1000 0 1000
1.1e-06 0.1
FSCN2
0.04
0.02
0
-1000 0 1000
3.6e-07 0.13
RPE65
0.04
0.02
0
-1000 0 1000
1.5e-06 0.068
ENSGALG00000054084
0.04
0.02
0
-1000 0 1000
3.2e-07 0.06
IGSF5
0.04
0.02
0
-1000 0 1000
2.7e-06 0.068
ENSGALG00000049669
0.04
0.02
0
-1000 0 1000
4.7e-07 0.072
NMU
0.04
0.02
0
-1000 0 1000
7.8e-07 0.066
NELL1
0.04
0.02
0
-1000 0 1000
1.7e-06 0.057
PDE1B
0.04
0.02
0
-1000 0 1000
1.1e-06 0.099
CRY2
0.04
0.02
0
-1000 0 1000
1.7e-06 0.11
CDK19
0.04
0.02
0
-1000 0 1000
5.8e-07 0.039
ENSGALG00000042708
0.04
0.02
0
-1000 0 1000
3.4e-07 0.11
ENSGALG00000042715
0.04
0.02
0
-1000 0 1000
7e-07 0.15

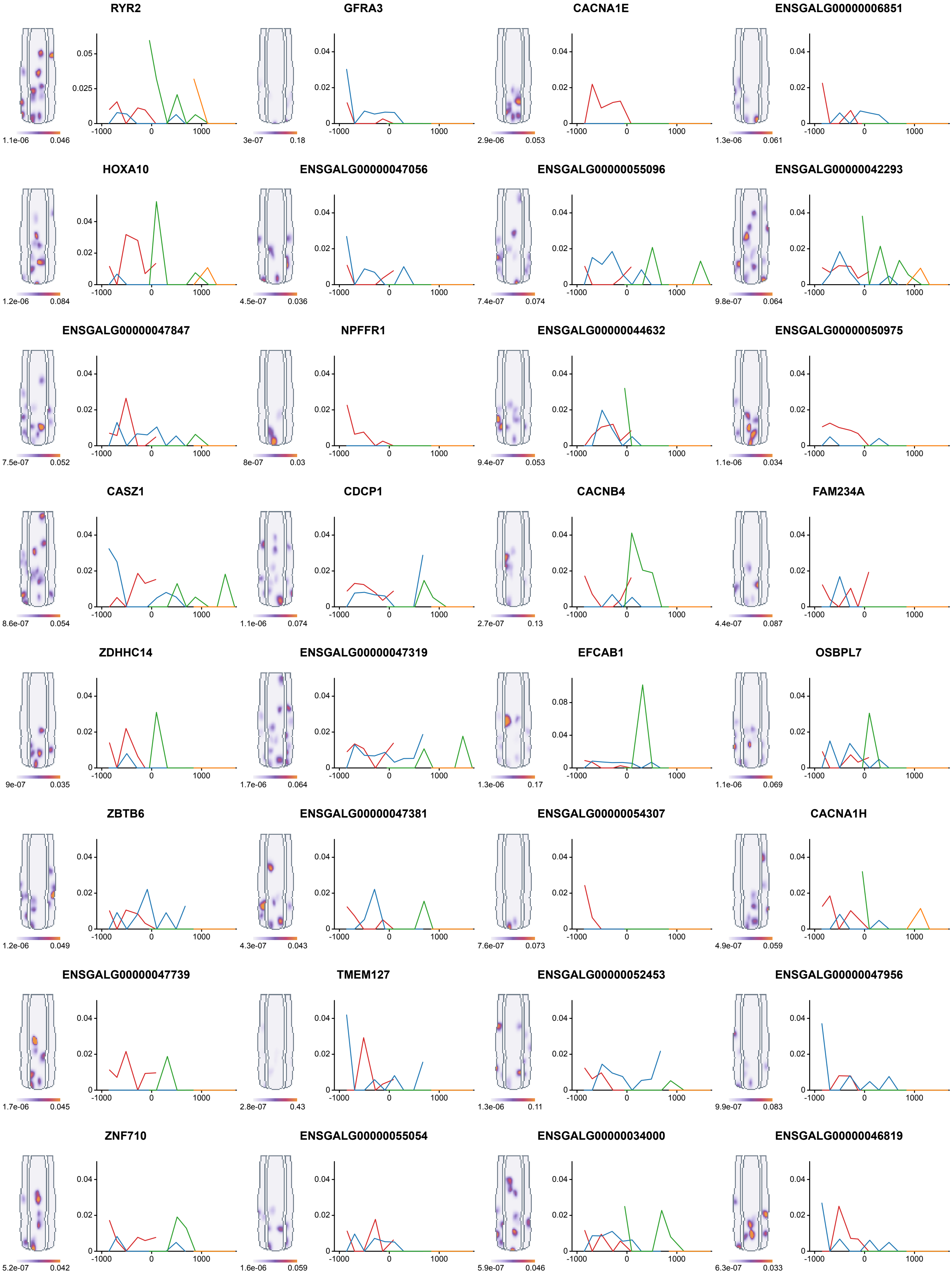

RYR2
0.05
0.025
0
-1000 0 1000
1.1e-06 0.046

GFRA3
0.04
0.02
0
-1000 0 1000
3e-07 0.18

CACNA1E
0.04
0.02
0
-1000 0 1000
2.9e-06 0.053

ENSGALG00000006851
0.04
0.02
0
-1000 0 1000
1.3e-06 0.061

HOXA10
0.04
0.02
0
-1000 0 1000
1.2e-06 0.084

ENSGALG00000047056
0.04
0.02
0
-1000 0 1000
4.5e-07 0.036

ENSGALG00000055096
0.04
0.02
0
-1000 0 1000
7.4e-07 0.074

ENSGALG00000042293
0.04
0.02
0
-1000 0 1000
9.8e-07 0.064

ENSGALG00000047847
0.04
0.02
0
-1000 0 1000
7.5e-07 0.052

NPFFR1
0.04
0.02
0
-1000 0 1000
8e-07 0.03

ENSGALG00000044632
0.04
0.02
0
-1000 0 1000
9.4e-07 0.053

ENSGALG00000050975
0.04
0.02
0
-1000 0 1000
1.1e-06 0.034

CASZ1
0.04
0.02
0
-1000 0 1000
8.6e-07 0.054

CDCP1
0.04
0.02
0
-1000 0 1000
1.1e-06 0.074

CACNB4
0.04
0.02
0
-1000 0 1000
2.7e-07 0.13

FAM234A
0.04
0.02
0
-1000 0 1000
4.4e-07 0.087

ZDHHC14
0.04
0.02
0
-1000 0 1000
9e-07 0.035

ENSGALG00000047319
0.04
0.02
0
-1000 0 1000
1.7e-06 0.064

EFCAB1
0.08
0.04
0
-1000 0 1000
1.3e-06 0.17

OSBPL7
0.04
0.02
0
-1000 0 1000
1.1e-06 0.069

ZBTB6
0.04
0.02
0
-1000 0 1000
1.2e-06 0.049

ENSGALG00000047381
0.04
0.02
0
-1000 0 1000
4.3e-07 0.043

ENSGALG00000054307
0.04
0.02
0
-1000 0 1000
7.6e-07 0.073

CACNA1H
0.04
0.02
0
-1000 0 1000
4.9e-07 0.059

ENSGALG00000047739
0.04
0.02
0
-1000 0 1000
1.7e-06 0.045

TMEM127
0.04
0.02
0
-1000 0 1000
2.8e-07 0.43

ENSGALG00000052453
0.04
0.02
0
-1000 0 1000
1.3e-06 0.11

ENSGALG00000047956
0.04
0.02
0
-1000 0 1000
9.9e-07 0.083

ZNF710
0.04
0.02
0
-1000 0 1000
5.2e-07 0.042

ENSGALG00000055054
0.04
0.02
0
-1000 0 1000
1.6e-06 0.059

ENSGALG00000034000
0.04
0.02
0
-1000 0 1000
5.9e-07 0.046

ENSGALG00000046819
0.04
0.02
0
-1000 0 1000
6.3e-07 0.033

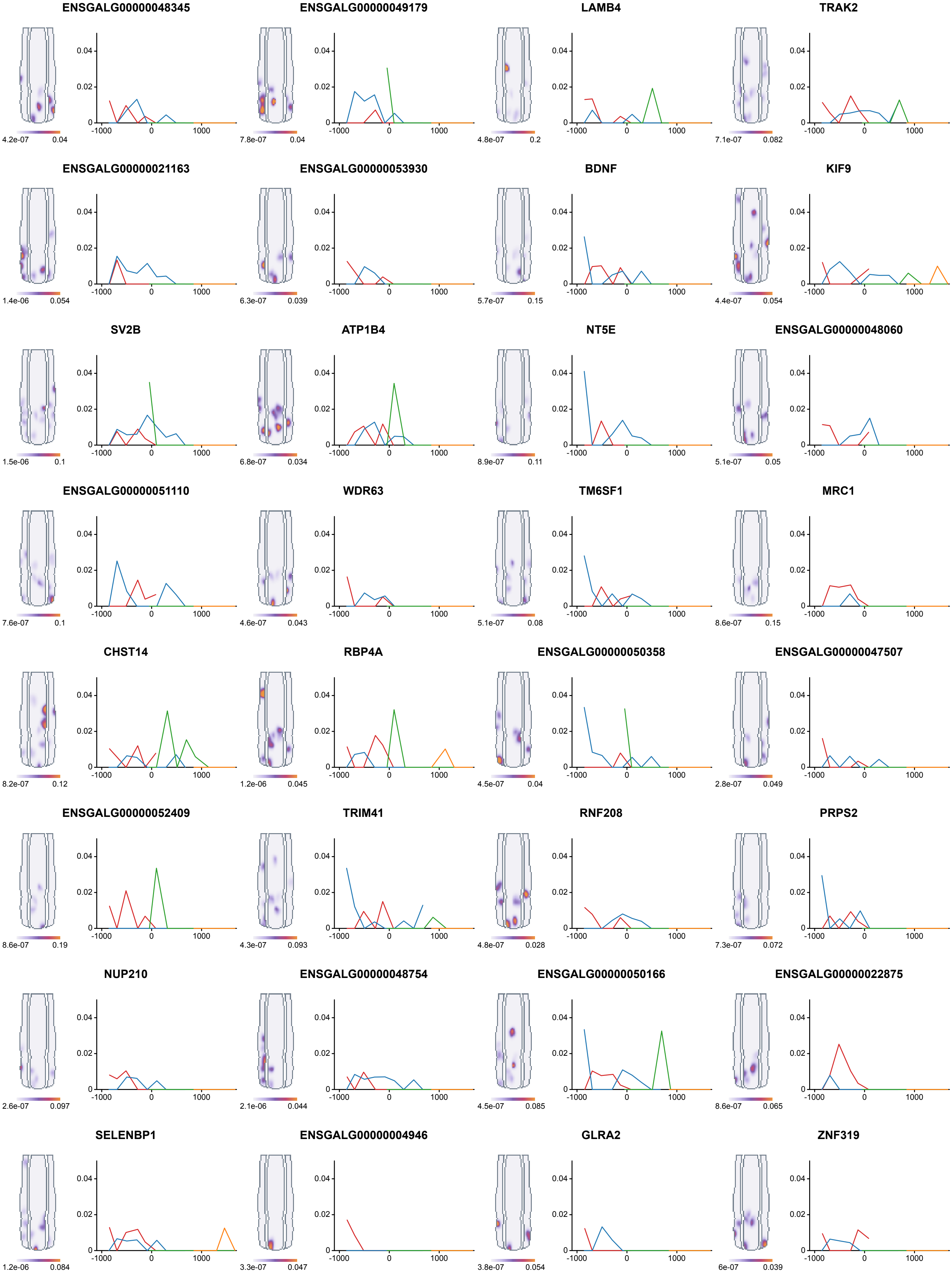


ENSGALG00000048345
0.04
0.02
0
-1000 0 1000
4.2e-07 0.04

ENSGALG00000049179
0.04
0.02
0
-1000 0 1000
7.8e-07 0.04

LAMB4
0.04
0.02
0
-1000 0 1000
4.8e-07 0.2

TRAK2
0.04
0.02
0
-1000 0 1000
7.1e-07 0.082

ENSGALG00000021163
0.04
0.02
0
-1000 0 1000
1.4e-06 0.054

ENSGALG00000053930
0.04
0.02
0
-1000 0 1000
6.3e-07 0.039

BDNF
0.04
0.02
0
-1000 0 1000
5.7e-07 0.15

KIF9
0.04
0.02
0
-1000 0 1000
4.4e-07 0.054

SV2B
0.04
0.02
0
-1000 0 1000
1.5e-06 0.1

ATP1B4
0.04
0.02
0
-1000 0 1000
6.8e-07 0.034

NT5E
0.04
0.02
0
-1000 0 1000
8.9e-07 0.11

ENSGALG00000048060
0.04
0.02
0
-1000 0 1000
5.1e-07 0.05

ENSGALG00000051110
0.04
0.02
0
-1000 0 1000
7.6e-07 0.1

WDR63
0.04
0.02
0
-1000 0 1000
4.6e-07 0.043

TM6SF1
0.04
0.02
0
-1000 0 1000
5.1e-07 0.08

MRC1
0.04
0.02
0
-1000 0 1000
8.6e-07 0.15

CHST14
0.04
0.02
0
-1000 0 1000
8.2e-07 0.12

RBP4A
0.04
0.02
0
-1000 0 1000
1.2e-06 0.045

ENSGALG00000050358
0.04
0.02
0
-1000 0 1000
4.5e-07 0.04

ENSGALG00000047507
0.04
0.02
0
-1000 0 1000
2.8e-07 0.049

ENSGALG00000052409
0.04
0.02
0
-1000 0 1000
8.6e-07 0.19

TRIM41
0.04
0.02
0
-1000 0 1000
4.3e-07 0.093

RNF208
0.04
0.02
0
-1000 0 1000
4.8e-07 0.028

PRPS2
0.04
0.02
0
-1000 0 1000
7.3e-07 0.072

NUP210
0.04
0.02
0
-1000 0 1000
2.6e-07 0.097

ENSGALG00000048754
0.04
0.02
0
-1000 0 1000
2.1e-06 0.044

ENSGALG00000050166
0.04
0.02
0
-1000 0 1000
4.5e-07 0.085

ENSGALG00000022875
0.04
0.02
0
-1000 0 1000
8.6e-07 0.065

SELENBP1
0.04
0.02
0
-1000 0 1000
1.2e-06 0.084

ENSGALG00000004946
0.04
0.02
0
-1000 0 1000
3.3e-07 0.047

GLRA2
0.04
0.02
0
-1000 0 1000
3.8e-07 0.054

ZNF319
0.04
0.02
0
-1000 0 1000
6e-07 0.039

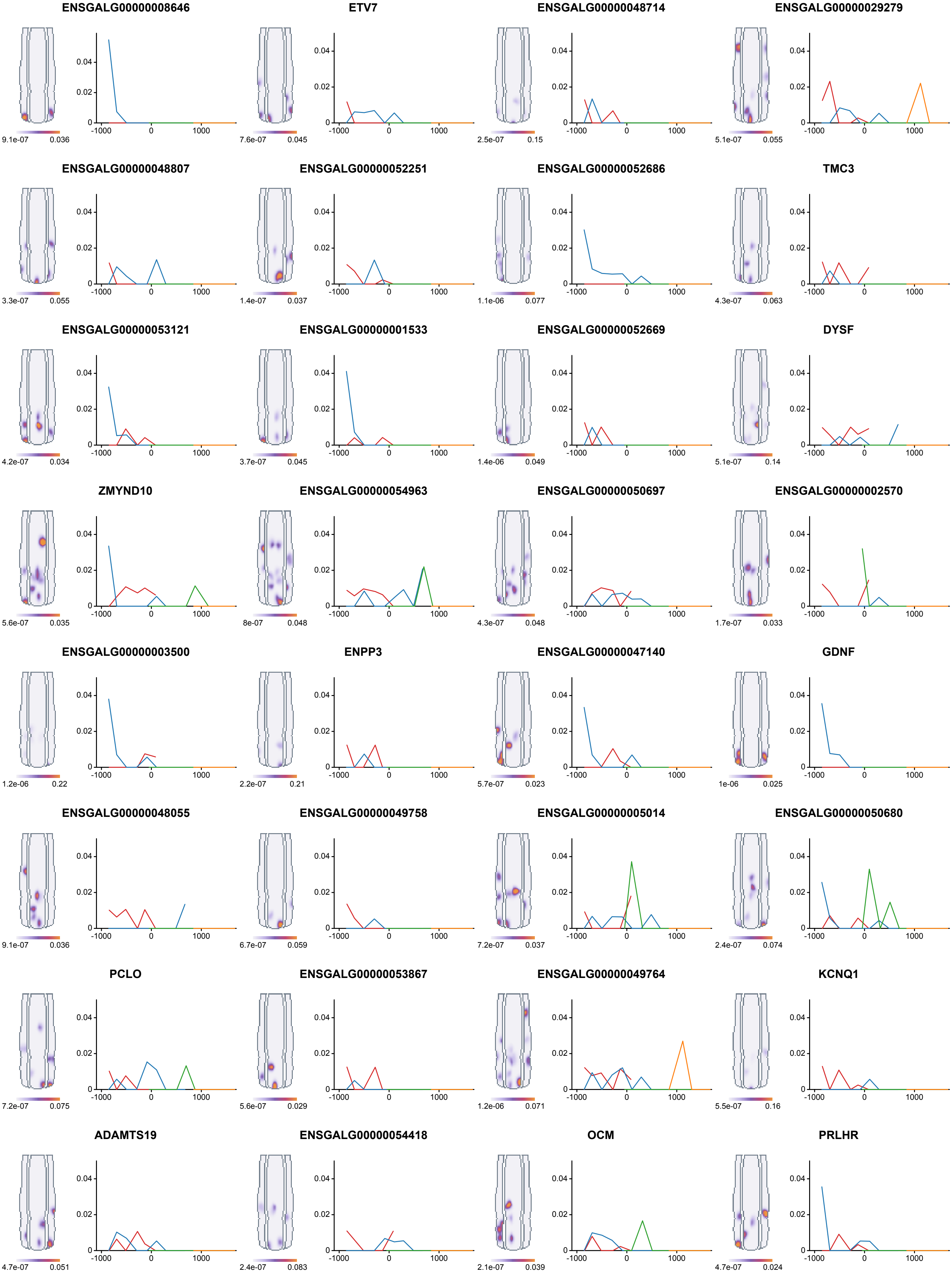

ENSGALG00000008646
0.04
0.02
0
-1000 0 1000
9.1e-07 0.036

ETV7
0.04
0.02
0
-1000 0 1000
7.6e-07 0.045

ENSGALG00000048714
0.04
0.02
0
-1000 0 1000
2.5e-07 0.15

ENSGALG00000029279
0.04
0.02
0
-1000 0 1000
5.1e-07 0.055

ENSGALG00000048807
0.04
0.02
0
-1000 0 1000
3.3e-07 0.055

ENSGALG00000052251
0.04
0.02
0
-1000 0 1000
1.4e-07 0.037

ENSGALG00000052686
0.04
0.02
0
-1000 0 1000
1.1e-06 0.077

TMC3
0.04
0.02
0
-1000 0 1000
4.3e-07 0.063

ENSGALG00000053121
0.04
0.02
0
-1000 0 1000
4.2e-07 0.034

ENSGALG00000001533
0.04
0.02
0
-1000 0 1000
3.7e-07 0.045

ENSGALG00000052669
0.04
0.02
0
-1000 0 1000
1.4e-06 0.049

DYSF
0.04
0.02
0
-1000 0 1000
5.1e-07 0.14

ZMYND10
0.04
0.02
0
-1000 0 1000
5.6e-07 0.035

ENSGALG00000054963
0.04
0.02
0
-1000 0 1000
8e-07 0.048

ENSGALG00000050697
0.04
0.02
0
-1000 0 1000
4.3e-07 0.048

ENSGALG00000002570
0.04
0.02
0
-1000 0 1000
1.7e-07 0.033

ENSGALG00000003500
0.04
0.02
0
-1000 0 1000
1.2e-06 0.22

ENPP3
0.04
0.02
0
-1000 0 1000
2.2e-07 0.21

ENSGALG00000047140
0.04
0.02
0
-1000 0 1000
5.7e-07 0.023

GDNF
0.04
0.02
0
-1000 0 1000
1e-06 0.025

ENSGALG00000048055
0.04
0.02
0
-1000 0 1000
9.1e-07 0.036

ENSGALG00000049758
0.04
0.02
0
-1000 0 1000
6.7e-07 0.059

ENSGALG00000005014
0.04
0.02
0
-1000 0 1000
7.2e-07 0.037

ENSGALG00000050680
0.04
0.02
0
-1000 0 1000
2.4e-07 0.074

PCLO
0.04
0.02
0
-1000 0 1000
7.2e-07 0.075

ENSGALG00000053867
0.04
0.02
0
-1000 0 1000
5.6e-07 0.029

ENSGALG00000049764
0.04
0.02
0
-1000 0 1000
1.2e-06 0.071

KCNQ1
0.04
0.02
0
-1000 0 1000
5.5e-07 0.16

ADAMTS19
0.04
0.02
0
-1000 0 1000
4.7e-07 0.051

ENSGALG00000054418
0.04
0.02
0
-1000 0 1000
2.4e-07 0.083

OCM
0.04
0.02
0
-1000 0 1000
2.1e-07 0.039

PRLHR
0.04
0.02
0
-1000 0 1000
4.7e-07 0.024

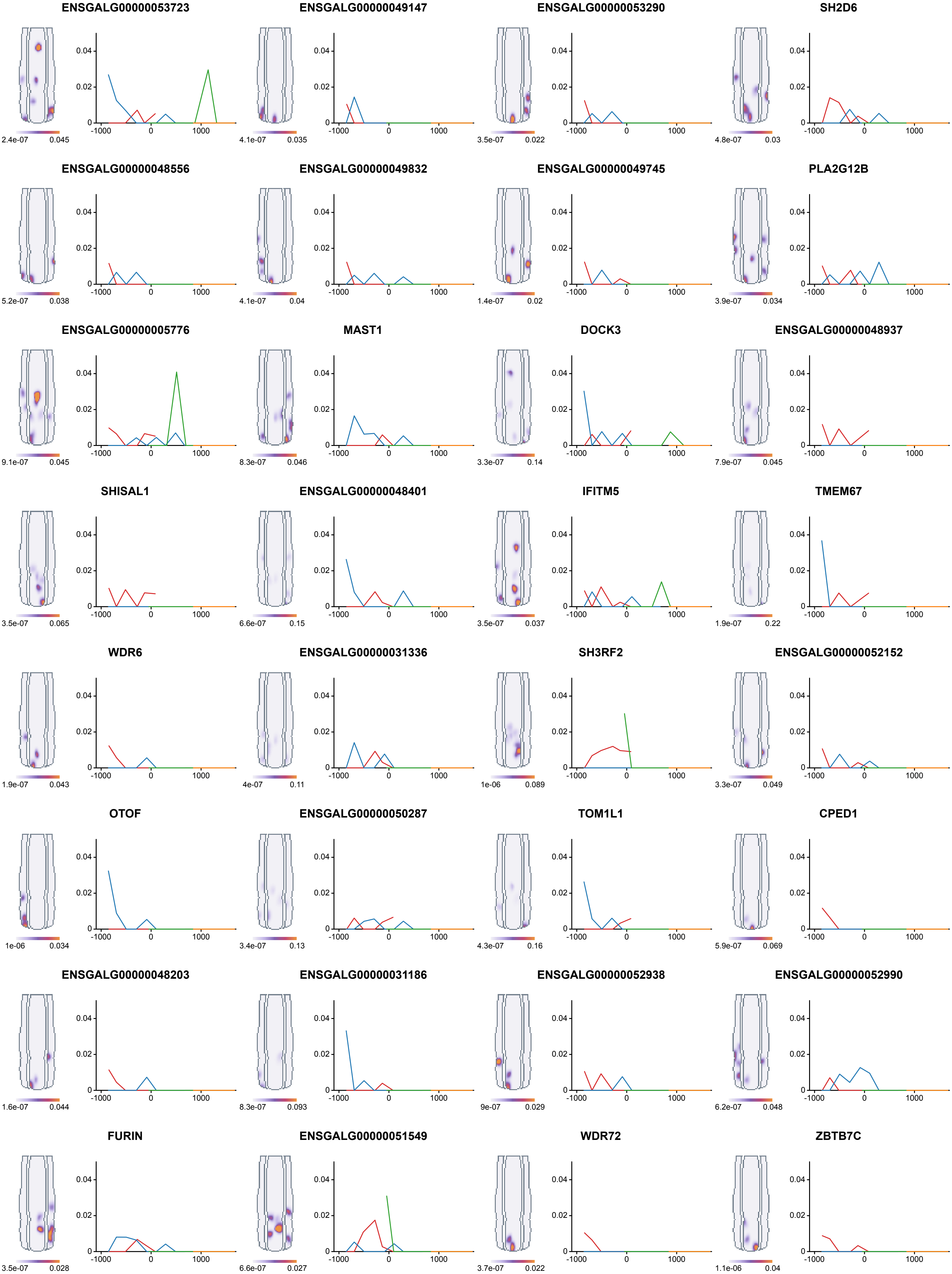

ENSGALG00000053723
0.04
0.02
0
-1000 0 1000
2.4e-07 0.045

ENSGALG00000049147
0.04
0.02
0
-1000 0 1000
4.1e-07 0.035

ENSGALG00000053290
0.04
0.02
0
-1000 0 1000
3.5e-07 0.022

SH2D6
0.04
0.02
0
-1000 0 1000
4.8e-07 0.03

ENSGALG00000048556
0.04
0.02
0
-1000 0 1000
5.2e-07 0.038

ENSGALG00000049832
0.04
0.02
0
-1000 0 1000
4.1e-07 0.04

ENSGALG00000049745
0.04
0.02
0
-1000 0 1000
1.4e-07 0.02

PLA2G12B
0.04
0.02
0
-1000 0 1000
3.9e-07 0.034

ENSGALG00000005776
0.04
0.02
0
-1000 0 1000
9.1e-07 0.045

MAST1
0.04
0.02
0
-1000 0 1000
8.3e-07 0.046

DOCK3
0.04
0.02
0
-1000 0 1000
3.3e-07 0.14

ENSGALG00000048937
0.04
0.02
0
-1000 0 1000
7.9e-07 0.045

SHISAL1
0.04
0.02
0
-1000 0 1000
3.5e-07 0.065

ENSGALG00000048401
0.04
0.02
0
-1000 0 1000
6.6e-07 0.15

IFITM5
0.04
0.02
0
-1000 0 1000
3.5e-07 0.037

TMEM67
0.04
0.02
0
-1000 0 1000
1.9e-07 0.22

WDR6
0.04
0.02
0
-1000 0 1000
1.9e-07 0.043

ENSGALG00000031336
0.04
0.02
0
-1000 0 1000
4e-07 0.11

SH3RF2
0.04
0.02
0
-1000 0 1000
1e-06 0.089

ENSGALG00000052152
0.04
0.02
0
-1000 0 1000
3.3e-07 0.049

OTOF
0.04
0.02
0
-1000 0 1000
1e-06 0.034

ENSGALG00000050287
0.04
0.02
0
-1000 0 1000
3.4e-07 0.13

TOM1L1
0.04
0.02
0
-1000 0 1000
4.3e-07 0.16

CPED1
0.04
0.02
0
-1000 0 1000
5.9e-07 0.069

ENSGALG00000048203
0.04
0.02
0
-1000 0 1000
1.6e-07 0.044

ENSGALG00000031186
0.04
0.02
0
-1000 0 1000
8.3e-07 0.093

ENSGALG00000052938
0.04
0.02
0
-1000 0 1000
9e-07 0.029

ENSGALG00000052990
0.04
0.02
0
-1000 0 1000
6.2e-07 0.048

FURIN
0.04
0.02
0
-1000 0 1000
3.5e-07 0.028

ENSGALG00000051549
0.04
0.02
0
-1000 0 1000
6.6e-07 0.027

WDR72
0.04
0.02
0
-1000 0 1000
3.7e-07 0.022

ZBTB7C
0.04
0.02
0
-1000 0 1000
1.1e-06 0.04

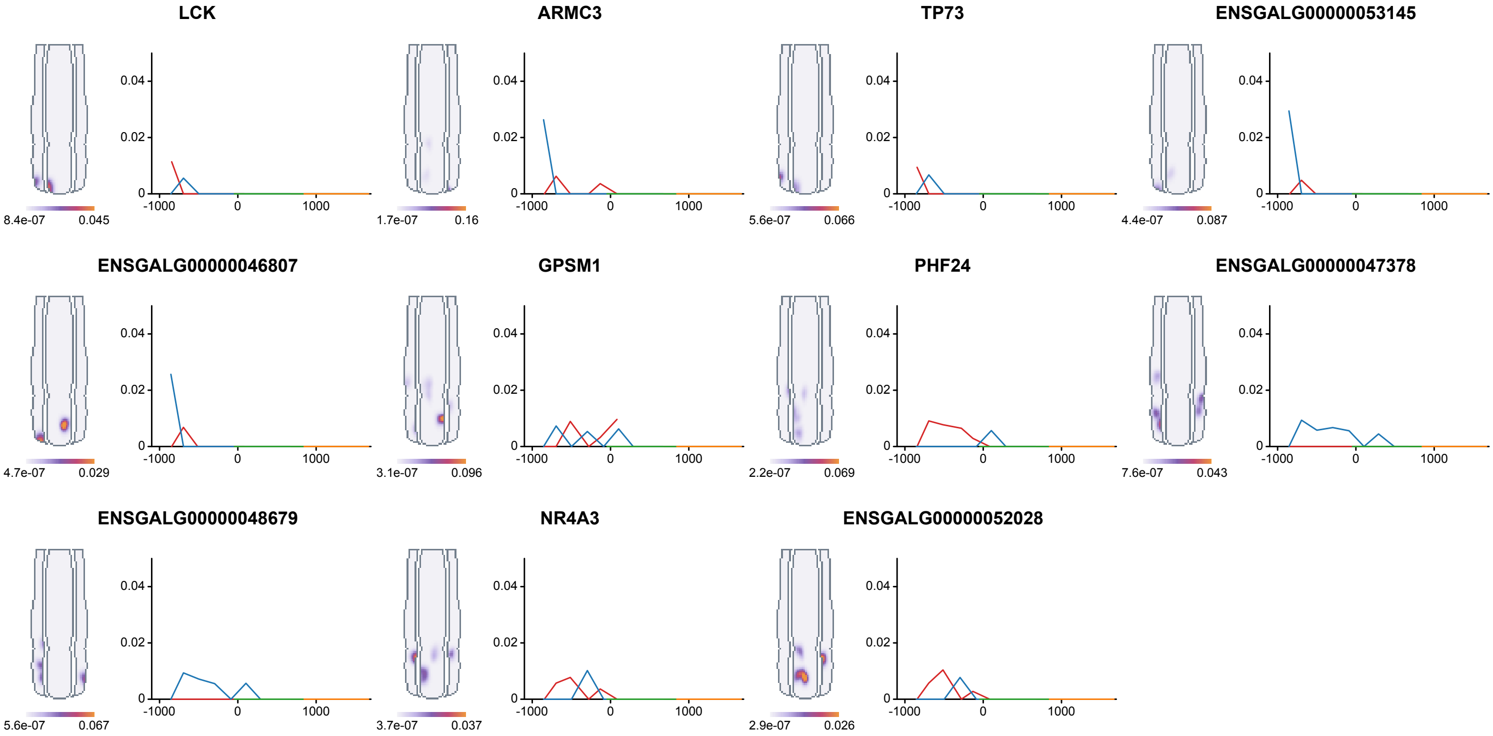

LCK
0.04
0.02
0
-1000
0
1000
8.4e-07
0.045
ARMC3
0.04
0.02
0
-1000
0
1000
1.7e-07
0.16
TP73
0.04
0.02
0
-1000
0
1000
5.6e-07
0.066
ENSGALG00000053145
0.04
0.02
0
-1000
0
1000
4.4e-07
0.087
ENSGALG00000046807
0.04
0.02
0
-1000
0
1000
4.7e-07
0.029
GPSM1
0.04
0.02
0
-1000
0
1000
3.1e-07
0.096
PHF24
0.04
0.02
0
-1000
0
1000
2.2e-07
0.069
ENSGALG00000047378
0.04
0.02
0
-1000
0
1000
7.6e-07
0.043
ENSGALG00000048679
0.04
0.02
0
-1000
0
1000
5.6e-07
0.067
NR4A3
0.04
0.02
0
-1000
0
1000
3.7e-07
0.037
ENSGALG00000052028
0.04
0.02
0
-1000
0
1000
2.9e-07
0.026
