## Supplemental Files 1-4 for "A tissue stiffness gradient patterns progenitor movements of the posterior body axis": Hernandez_et_al_Supplementary_File4.pdf

### Supplmentary file 4:
Chicken 10 somite embryo data, decreasing gradient.

### A tissue stiffness gradient patterns progenitor movements of the posterior body axis.


Ana R. Hernandez-Rodriguez[1,2], Kiara H.Y. Kok[1,2], Joana M. N. Vidigueira[1,2], Alexander Winkel[2], Zekun Wu[3], Yisha Lan[1,2], Olivia C. Wells[1], Ameera Cunningham[2], Lucas Bray[1], Adam J. Reid[1], Leqian Yu[3], Kristian Franze[2,4,5], Fengzhu Xiong[1,2,6,*]

[1]Gurdon Institute, University of Cambridge, Cambridge, UK
[2]Department of Physiology, Development and Neuroscience, University of Cambridge, Cambridge, UK
[3]Institute of Zoology, Chinese Academy of Sciences, Beijing, China
[4]Friedrich-Alexander-Universität Erlangen-Nürnberg, Erlangen, Germany
[5]Max-Planck-Zentrum für Physik und Medizin, Erlangen, Germany
[6]Lead contact

*correspondence: fx220@cam.ac.uk


Here we present all identified genes with a decreasing gradient of expression, from anterior to posterior, in chicken 10 somite embryo data. The graphs below show the spatial distribution of neural (green), somites (yellow), presomitic mesoderm (PSM, blue) and neuromesodermal prgenitors (NMP, red). The x axis is the relative position is z, from anterior to posterior in the tissue. The y axis represents mean expression (log-normalised). Genes are listed by steepness of expression gradient.

Tissue reference for expression maps

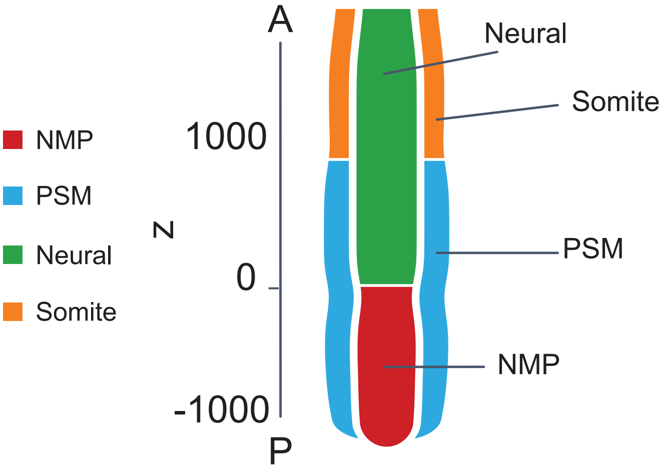

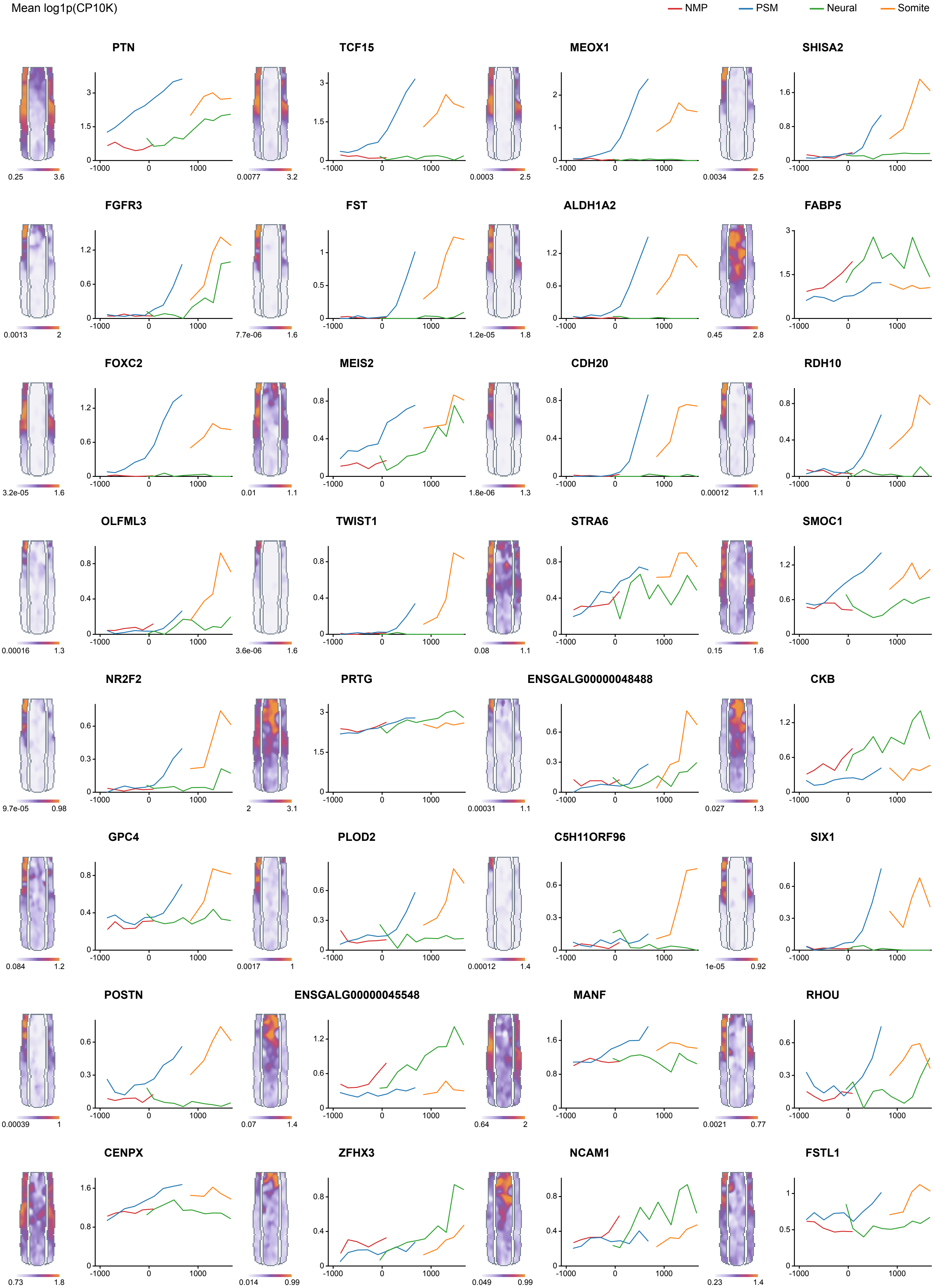

Mean log1p(CP10K)
NMP
PSM
Neural
Somite
PTN
0.25 3.6
0 1.5 3
-1000 0 1000
TCF15
0.0077 3.2
0 1.5 3
-1000 0 1000
MEOX1
0.0003 2.5
0 1 2
-1000 0 1000
SHISA2
0.0034 2.5
0 0.8 1.6
-1000 0 1000
FGFR3
0.0013 2
0 0.6 1.2
-1000 0 1000
FST
7.7e-06 1.6
0 0.5 1
-1000 0 1000
ALDH1A2
1.2e-05 1.8
0 0.6 1.2
-1000 0 1000
FABP5
0.45 2.8
0 1.5 3
-1000 0 1000
FOXC2
3.2e-05 1.6
0 0.6 1.2
-1000 0 1000
MEIS2
0.01 1.1
0 0.4 0.8
-1000 0 1000
CDH20
1.8e-06 1.3
0 0.4 0.8
-1000 0 1000
RDH10
0.00012 1.1
0 0.4 0.8
-1000 0 1000
OLFML3
0.00016 1.3
0 0.4 0.8
-1000 0 1000
TWIST1
3.6e-06 1.6
0 0.4 0.8
-1000 0 1000
STRA6
0.08 1.1
0 0.4 0.8
-1000 0 1000
SMOC1
0.15 1.6
0 0.6 1.2
-1000 0 1000
NR2F2
9.7e-05 0.98
0 0.3 0.6
-1000 0 1000
PRTG
2 3.1
0 1.5 3
-1000 0 1000
ENSGALG00000048488
0.00031 1.1
0 0.3 0.6
-1000 0 1000
CKB
0.027 1.3
0 0.6 1.2
-1000 0 1000
GPC4
0.084 1.2
0 0.4 0.8
-1000 0 1000
PLOD2
0.0017 1
0 0.3 0.6
-1000 0 1000
C5H11ORF96
0.00012 1.4
0 0.3 0.6
-1000 0 1000
SIX1
1e-05 0.92
0 0.3 0.6
-1000 0 1000
POSTN
0.00039 1
0 0.3 0.6
-1000 0 1000
ENSGALG00000045548
0.07 1.4
0 0.6 1.2
-1000 0 1000
MANF
0.64 2
0 0.8 1.6
-1000 0 1000
RHOU
0.0021 0.77
0 0.3 0.6
-1000 0 1000
CENPX
0.73 1.8
0 0.8 1.6
-1000 0 1000
ZFHX3
0.014 0.99
0 0.4 0.8
-1000 0 1000
NCAM1
0.049 0.99
0 0.4 0.8
-1000 0 1000
FSTL1
0.23 1.4
0 0.5 1
-1000 0 1000

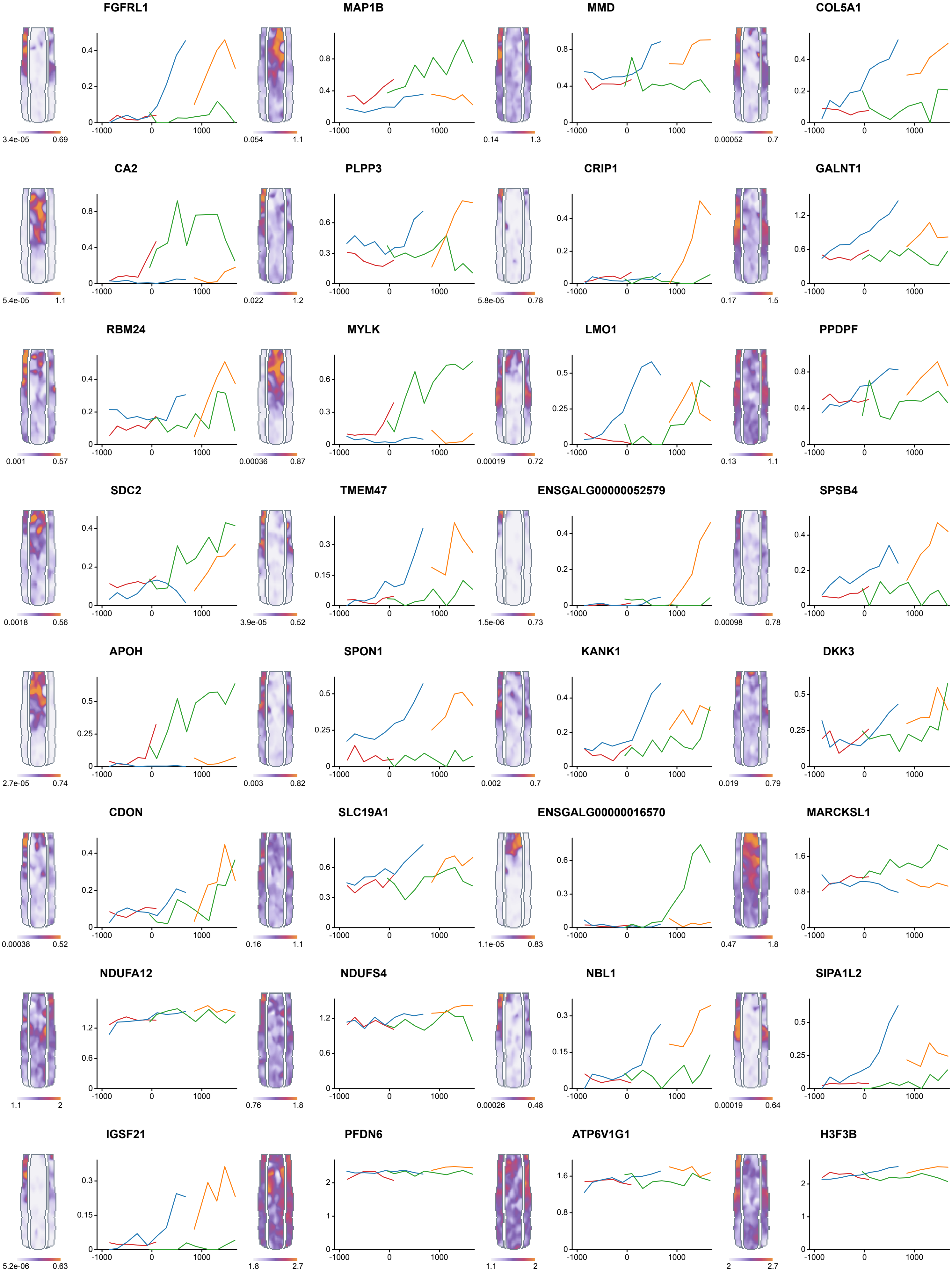

FGFRL1
0, 0.2, 0.4
-1000, 0, 1000
3.4e-05, 0.69
MAP1B
0, 0.4, 0.8
-1000, 0, 1000
0.054, 1.1
MMD
0, 0.4, 0.8
-1000, 0, 1000
0.14, 1.3
COL5A1
0, 0.2, 0.4
-1000, 0, 1000
0.00052, 0.7
CA2
0, 0.4, 0.8
-1000, 0, 1000
5.4e-05, 1.1
PLPP3
0, 0.3, 0.6
-1000, 0, 1000
0.022, 1.2
CRIP1
0, 0.2, 0.4
-1000, 0, 1000
5.8e-05, 0.78
GALNT1
0, 0.6, 1.2
-1000, 0, 1000
0.17, 1.5
RBM24
0, 0.2, 0.4
-1000, 0, 1000
0.001, 0.57
MYLK
0, 0.3, 0.6
-1000, 0, 1000
0.00036, 0.87
LMO1
0, 0.25, 0.5
-1000, 0, 1000
0.00019, 0.72
PPDPF
0, 0.4, 0.8
-1000, 0, 1000
0.13, 1.1
SDC2
0, 0.2, 0.4
-1000, 0, 1000
0.0018, 0.56
TMEM47
0, 0.15, 0.3
-1000, 0, 1000
3.9e-05, 0.52
ENSGALG00000052579
0, 0.2, 0.4
-1000, 0, 1000
1.5e-06, 0.73
SPSB4
0, 0.2, 0.4
-1000, 0, 1000
0.00098, 0.78
APOH
0, 0.25, 0.5
-1000, 0, 1000
2.7e-05, 0.74
SPON1
0, 0.25, 0.5
-1000, 0, 1000
0.003, 0.82
KANK1
0, 0.2, 0.4
-1000, 0, 1000
0.002, 0.7
DKK3
0, 0.25, 0.5
-1000, 0, 1000
0.019, 0.79
CDON
0, 0.2, 0.4
-1000, 0, 1000
0.00038, 0.52
SLC19A1
0, 0.3, 0.6
-1000, 0, 1000
0.16, 1.1
ENSGALG00000016570
0, 0.3, 0.6
-1000, 0, 1000
1.1e-05, 0.83
MARCKSL1
0, 0.8, 1.6
-1000, 0, 1000
0.47, 1.8
NDUFA12
0, 0.6, 1.2
-1000, 0, 1000
1.1, 2
NDUFS4
0, 0.6, 1.2
-1000, 0, 1000
0.76, 1.8
NBL1
0, 0.15, 0.3
-1000, 0, 1000
0.00026, 0.48
SIPA1L2
0, 0.25, 0.5
-1000, 0, 1000
0.00019, 0.64
IGSF21
0, 0.15, 0.3
-1000, 0, 1000
5.2e-06, 0.63
PFDN6
0, 1, 2
-1000, 0, 1000
1.8, 2.7
ATP6V1G1
0, 0.8, 1.6
-1000, 0, 1000
1.1, 2
H3F3B
0, 1, 2
-1000, 0, 1000
2, 2.7

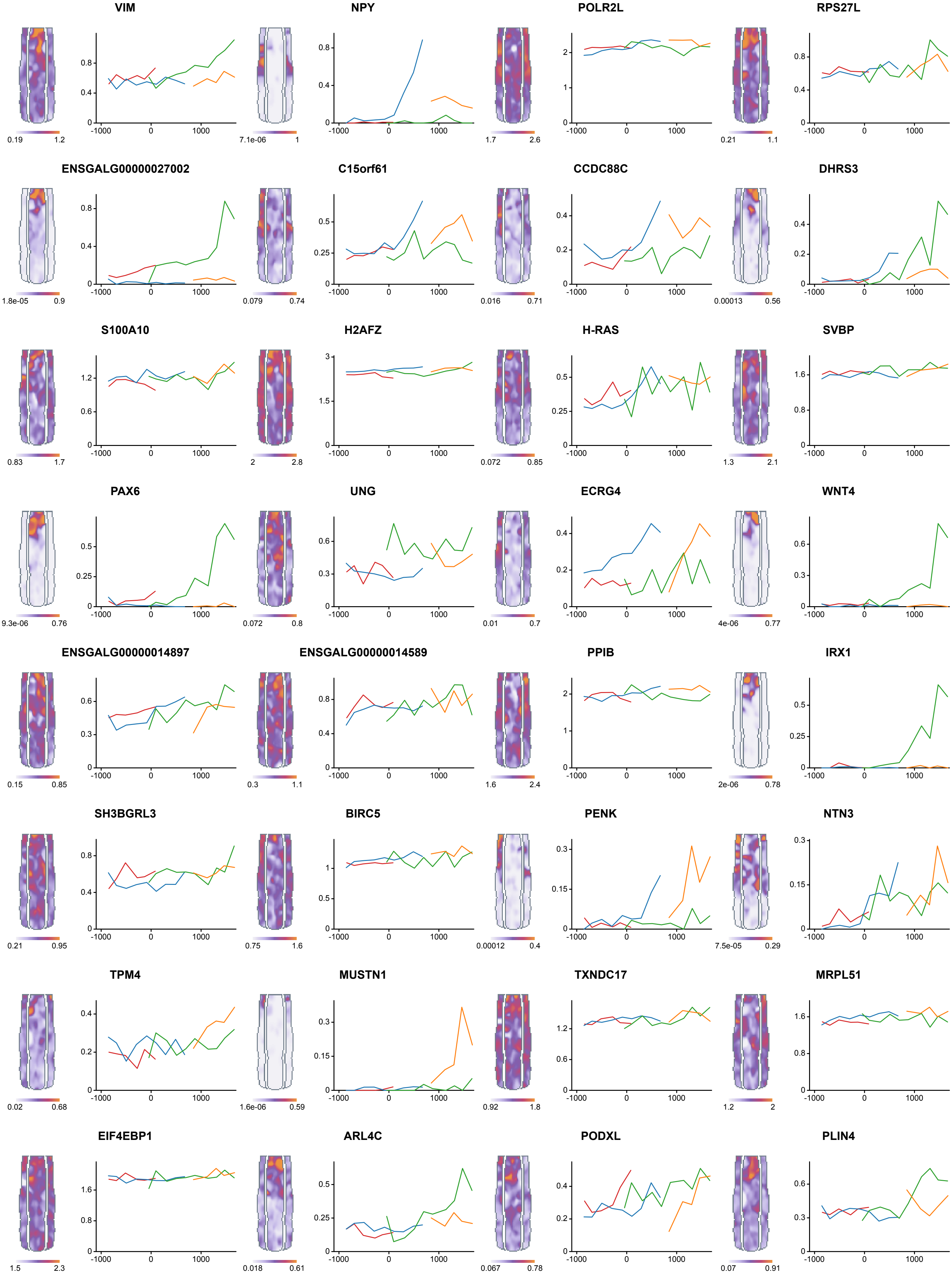

VIM
0.8 0.4 0
-1000 0 1000
0.19 1.2
NPY
0.8 0.4 0
-1000 0 1000
7.1e-06 1
POLR2L
2 1 0
-1000 0 1000
1.7 2.6
RPS27L
0.8 0.4 0
-1000 0 1000
0.21 1.1
ENSGALG00000027002
0.8 0.4 0
-1000 0 1000
1.8e-05 0.9
C15orf61
0.5 0.25 0
-1000 0 1000
0.079 0.74
CCDC88C
0.4 0.2 0
-1000 0 1000
0.016 0.71
DHRS3
0.4 0.2 0
-1000 0 1000
0.00013 0.56
S100A10
1.2 0.6 0
-1000 0 1000
0.83 1.7
H2AFZ
3 1.5 0
-1000 0 1000
2 2.8
H-RAS
0.5 0.25 0
-1000 0 1000
0.072 0.85
SVBP
1.6 0.8 0
-1000 0 1000
1.3 2.1
PAX6
0.5 0.25 0
-1000 0 1000
9.3e-06 0.76
UNG
0.6 0.3 0
-1000 0 1000
0.072 0.8
ECRG4
0.4 0.2 0
-1000 0 1000
0.01 0.7
WNT4
0.6 0.3 0
-1000 0 1000
4e-06 0.77
ENSGALG00000014897
0.6 0.3 0
-1000 0 1000
0.15 0.85
ENSGALG00000014589
0.8 0.4 0
-1000 0 1000
0.3 1.1
PPIB
2 1 0
-1000 0 1000
1.6 2.4
IRX1
0.5 0.25 0
-1000 0 1000
2e-06 0.78
SH3BGRL3
0.8 0.4 0
-1000 0 1000
0.21 0.95
BIRC5
1 0.5 0
-1000 0 1000
0.75 1.6
PENK
0.3 0.15 0
-1000 0 1000
0.00012 0.4
NTN3
0.3 0.15 0
-1000 0 1000
7.5e-05 0.29
TPM4
0.4 0.2 0
-1000 0 1000
0.02 0.68
MUSTN1
0.3 0.15 0
-1000 0 1000
1.6e-06 0.59
TXNDC17
1.2 0.6 0
-1000 0 1000
0.92 1.8
MRPL51
1.6 0.8 0
-1000 0 1000
1.2 2
EIF4EBP1
1.6 0.8 0
-1000 0 1000
1.5 2.3
ARL4C
0.5 0.25 0
-1000 0 1000
0.018 0.61
PODXL
0.4 0.2 0
-1000 0 1000
0.067 0.78
PLIN4
0.6 0.3 0
-1000 0 1000
0.07 0.91

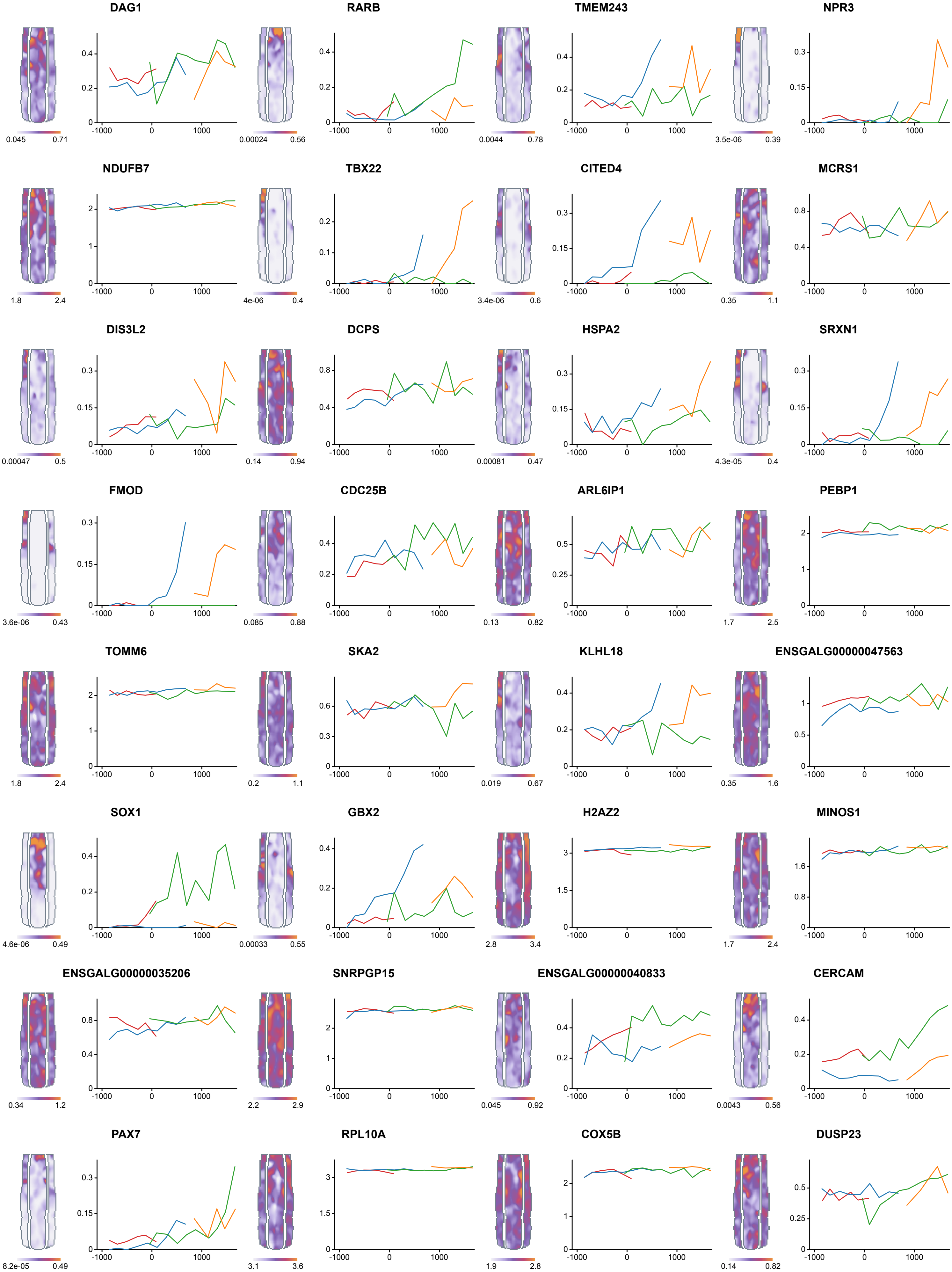

DAG1
0.4
0.2
0
-1000 0 1000
0.045 0.71
RARB
0.4
0.2
0
-1000 0 1000
0.00024 0.56
TMEM243
0.4
0.2
0
-1000 0 1000
0.0044 0.78
NPR3
0.3
0.15
0
-1000 0 1000
3.5e-06 0.39
NDUFB7
2
1
0
-1000 0 1000
1.8 2.4
TBX22
0.2
0.1
0
-1000 0 1000
4e-06 0.4
CITED4
0.3
0.15
0
-1000 0 1000
3.4e-06 0.6
MCRS1
0.8
0.4
0
-1000 0 1000
0.35 1.1
DIS3L2
0.3
0.15
0
-1000 0 1000
0.00047 0.5
DCPS
0.8
0.4
0
-1000 0 1000
0.14 0.94
HSPA2
0.3
0.15
0
-1000 0 1000
0.00081 0.47
SRXN1
0.3
0.15
0
-1000 0 1000
4.3e-05 0.4
FMOD
0.3
0.15
0
-1000 0 1000
3.6e-06 0.43
CDC25B
0.4
0.2
0
-1000 0 1000
0.085 0.88
ARL6IP1
0.5
0.25
0
-1000 0 1000
0.13 0.82
PEBP1
2
1
0
-1000 0 1000
1.7 2.5
TOMM6
2
1
0
-1000 0 1000
1.8 2.4
SKA2
0.6
0.3
0
-1000 0 1000
0.2 1.1
KLHL18
0.4
0.2
0
-1000 0 1000
0.019 0.67
ENSGALG00000047563
1
0.5
0
-1000 0 1000
0.35 1.6
SOX1
0.4
0.2
0
-1000 0 1000
4.6e-06 0.49
GBX2
0.4
0.2
0
-1000 0 1000
0.00033 0.55
H2AZ2
3
1.5
0
-1000 0 1000
2.8 3.4
MINOS1
1.6
0.8
0
-1000 0 1000
1.7 2.4
ENSGALG00000035206
0.8
0.4
0
-1000 0 1000
0.34 1.2
SNRPGP15
2
1
0
-1000 0 1000
2.2 2.9
ENSGALG00000040833
0.4
0.2
0
-1000 0 1000
0.045 0.92
CERCAM
0.4
0.2
0
-1000 0 1000
0.0043 0.56
PAX7
0.3
0.15
0
-1000 0 1000
8.2e-05 0.49
RPL10A
3
1.5
0
-1000 0 1000
3.1 3.6
COX5B
2
1
0
-1000 0 1000
1.9 2.8
DUSP23
0.5
0.25
0
-1000 0 1000
0.14 0.82

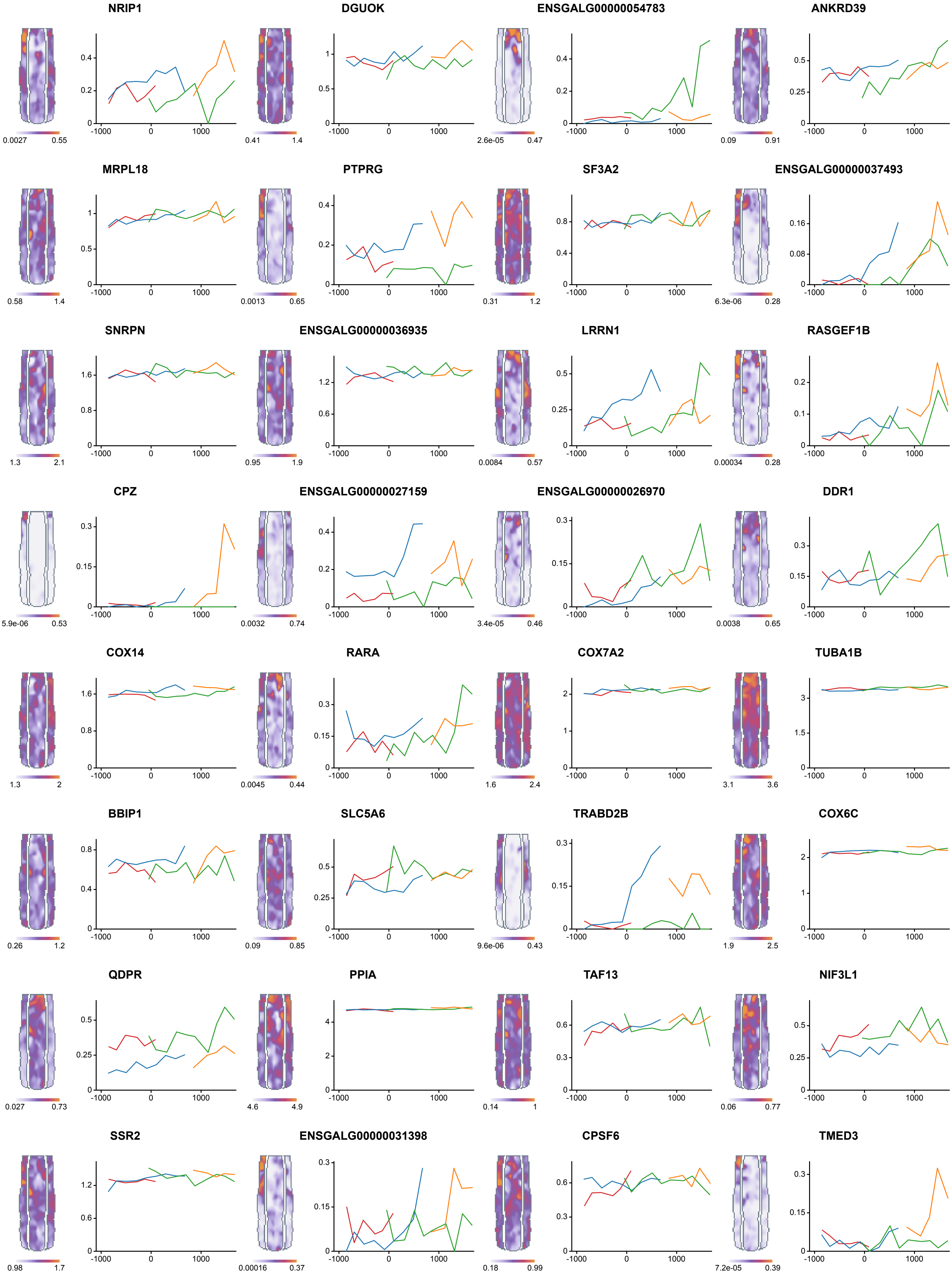

NRIP1
0.4
0.2
0
-1000 0 1000
0.0027 0.55
DGUOK
1
0.5
0
-1000 0 1000
0.41 1.4
ENSGALG00000054783
0.4
0.2
0
-1000 0 1000
2.6e-05 0.47
ANKRD39
0.5
0.25
0
-1000 0 1000
0.09 0.91
MRPL18
1
0.5
0
-1000 0 1000
0.58 1.4
PTPRG
0.4
0.2
0
-1000 0 1000
0.0013 0.65
SF3A2
0.8
0.4
0
-1000 0 1000
0.31 1.2
ENSGALG00000037493
0.16
0.08
0
-1000 0 1000
6.3e-06 0.28
SNRPN
1.6
0.8
0
-1000 0 1000
1.3 2.1
ENSGALG00000036935
1.2
0.6
0
-1000 0 1000
0.95 1.9
LRRN1
0.5
0.25
0
-1000 0 1000
0.0084 0.57
RASGEF1B
0.2
0.1
0
-1000 0 1000
0.00034 0.28
CPZ
0.3
0.15
0
-1000 0 1000
5.9e-06 0.53
ENSGALG00000027159
0.4
0.2
0
-1000 0 1000
0.0032 0.74
ENSGALG00000026970
0.3
0.15
0
-1000 0 1000
3.4e-05 0.46
DDR1
0.3
0.15
0
-1000 0 1000
0.0038 0.65
COX14
1.6
0.8
0
-1000 0 1000
1.3 2
RARA
0.3
0.15
0
-1000 0 1000
0.0045 0.44
COX7A2
2
1
0
-1000 0 1000
1.6 2.4
TUBA1B
3
1.5
0
-1000 0 1000
3.1 3.6
BBIP1
0.8
0.4
0
-1000 0 1000
0.26 1.2
SLC5A6
0.5
0.25
0
-1000 0 1000
0.09 0.85
TRABD2B
0.3
0.15
0
-1000 0 1000
9.6e-06 0.43
COX6C
2
1
0
-1000 0 1000
1.9 2.5
QDPR
0.5
0.25
0
-1000 0 1000
0.027 0.73
PPIA
4
2
0
-1000 0 1000
4.6 4.9
TAF13
0.6
0.3
0
-1000 0 1000
0.14 1
NIF3L1
0.5
0.25
0
-1000 0 1000
0.06 0.77
SSR2
1.2
0.6
0
-1000 0 1000
0.98 1.7
ENSGALG00000031398
0.3
0.15
0
-1000 0 1000
0.00016 0.37
CPSF6
0.6
0.3
0
-1000 0 1000
0.18 0.99
TMED3
0.3
0.15
0
-1000 0 1000
7.2e-05 0.39

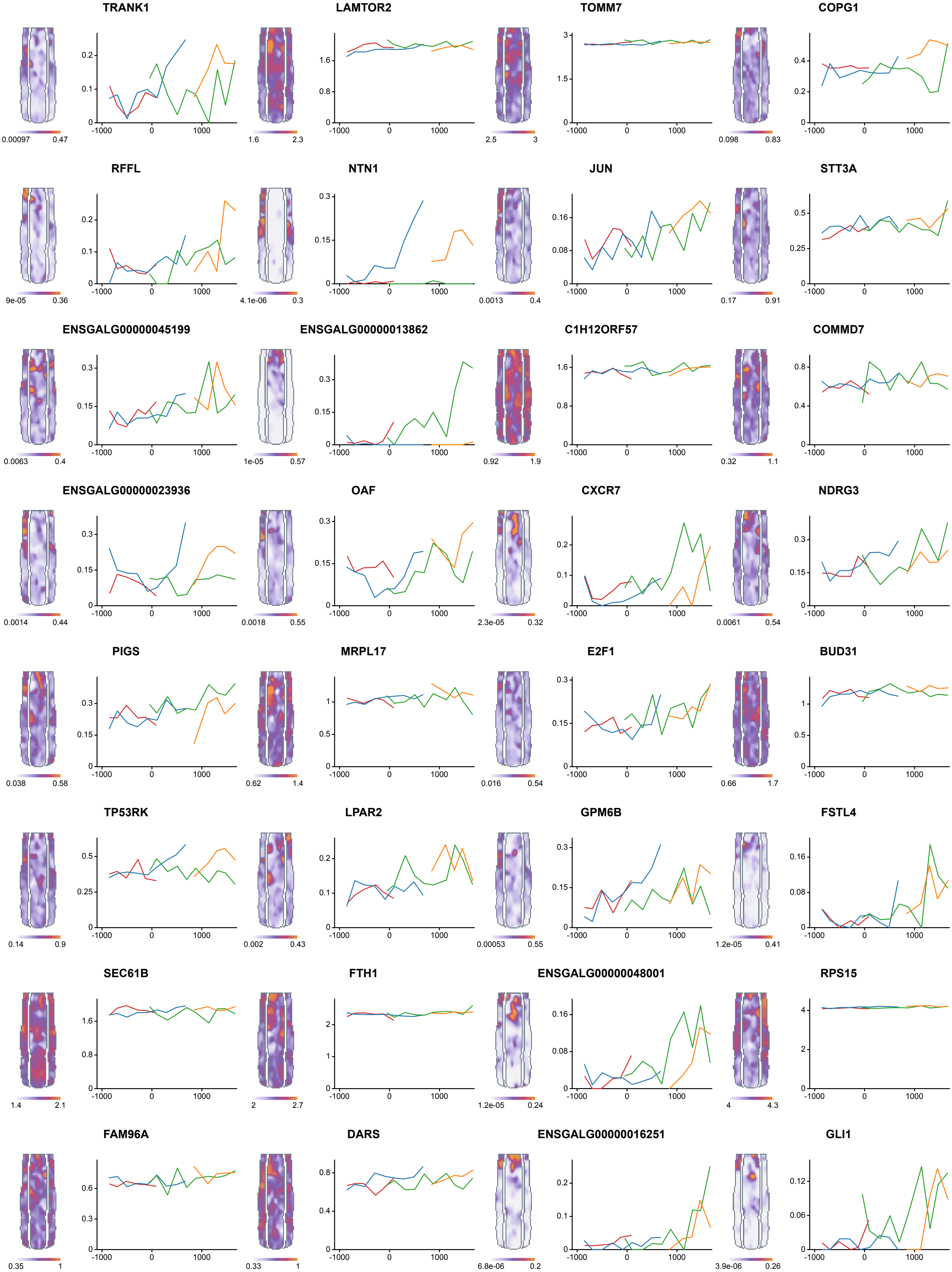

TRANK1
0.2
0.1
0
-1000 0 1000
0.00097 0.47
LAMTOR2
1.6
0.8
0
-1000 0 1000
1.6 2.3
TOMM7
3
1.5
0
-1000 0 1000
2.5 3
COPG1
0.4
0.2
0
-1000 0 1000
0.098 0.83
RFFL
0.2
0.1
0
-1000 0 1000
9e-05 0.36
NTN1
0.3
0.15
0
-1000 0 1000
4.1e-06 0.3
JUN
0.16
0.08
0
-1000 0 1000
0.0013 0.4
STT3A
0.5
0.25
0
-1000 0 1000
0.17 0.91
ENSGALG00000045199
0.3
0.15
0
-1000 0 1000
0.0063 0.4
ENSGALG00000013862
0.3
0.15
0
-1000 0 1000
1e-05 0.57
C1H12ORF57
1.6
0.8
0
-1000 0 1000
0.92 1.9
COMMD7
0.8
0.4
0
-1000 0 1000
0.32 1.1
ENSGALG00000023936
0.3
0.15
0
-1000 0 1000
0.0014 0.44
OAF
0.3
0.15
0
-1000 0 1000
0.0018 0.55
CXCR7
0.2
0.1
0
-1000 0 1000
2.3e-05 0.32
NDRG3
0.3
0.15
0
-1000 0 1000
0.0061 0.54
PIGS
0.3
0.15
0
-1000 0 1000
0.038 0.58
MRPL17
1
0.5
0
-1000 0 1000
0.62 1.4
E2F1
0.3
0.15
0
-1000 0 1000
0.016 0.54
BUD31
1
0.5
0
-1000 0 1000
0.66 1.7
TP53RK
0.5
0.25
0
-1000 0 1000
0.14 0.9
LPAR2
0.2
0.1
0
-1000 0 1000
0.002 0.43
GPM6B
0.3
0.15
0
-1000 0 1000
0.00053 0.55
FSTL4
0.16
0.08
0
-1000 0 1000
1.2e-05 0.41
SEC61B
1.6
0.8
0
-1000 0 1000
1.4 2.1
FTH1
2
1
0
-1000 0 1000
2 2.7
ENSGALG00000048001
0.16
0.08
0
-1000 0 1000
1.2e-05 0.24
RPS15
4
2
0
-1000 0 1000
4 4.3
FAM96A
0.6
0.3
0
-1000 0 1000
0.35 1
DARS
0.8
0.4
0
-1000 0 1000
0.33 1
ENSGALG00000016251
0.2
0.1
0
-1000 0 1000
6.8e-06 0.2
GLI1
0.12
0.06
0
-1000 0 1000
3.9e-06 0.26

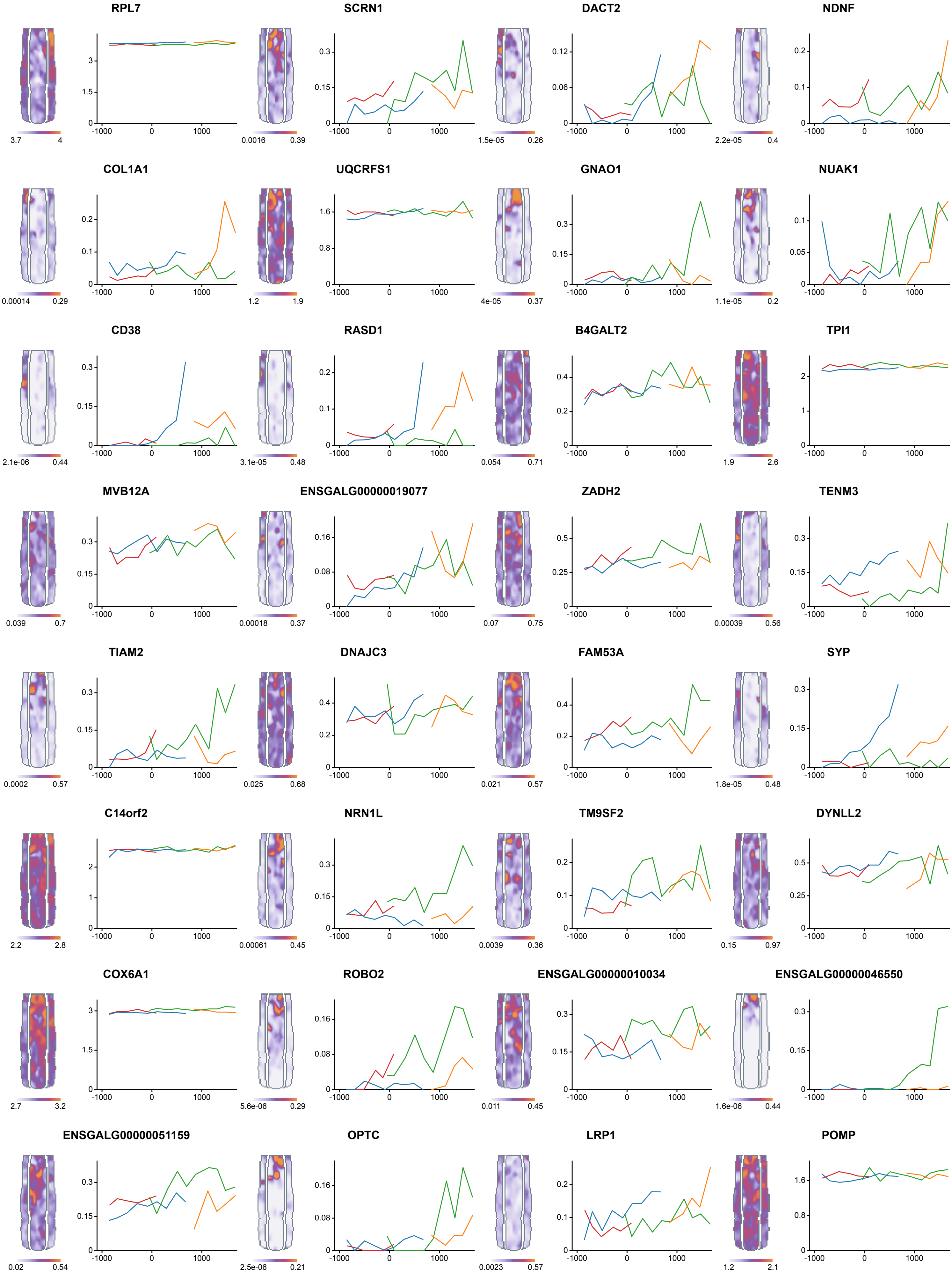

RPL7
3.7 4
0 1.5 3
-1000 0 1000
SCRN1
0.0016 0.39
0 0.15 0.3
-1000 0 1000
DACT2
1.5e-05 0.26
0 0.06 0.12
-1000 0 1000
NDNF
2.2e-05 0.4
0 0.1 0.2
-1000 0 1000
COL1A1
0.00014 0.29
0 0.1 0.2
-1000 0 1000
UQCRFS1
1.2 1.9
0 0.8 1.6
-1000 0 1000
GNAO1
4e-05 0.37
0 0.15 0.3
-1000 0 1000
NUAK1
1.1e-05 0.2
0 0.05 0.1
-1000 0 1000
CD38
2.1e-06 0.44
0 0.15 0.3
-1000 0 1000
RASD1
3.1e-05 0.48
0 0.1 0.2
-1000 0 1000
B4GALT2
0.054 0.71
0 0.2 0.4
-1000 0 1000
TPI1
1.9 2.6
0 1 2
-1000 0 1000
MVB12A
0.039 0.7
0 0.15 0.3
-1000 0 1000
ENSGALG00000019077
0.00018 0.37
0 0.08 0.16
-1000 0 1000
ZADH2
0.07 0.75
0 0.25 0.5
-1000 0 1000
TENM3
0.00039 0.56
0 0.15 0.3
-1000 0 1000
TIAM2
0.0002 0.57
0 0.15 0.3
-1000 0 1000
DNAJC3
0.025 0.68
0 0.2 0.4
-1000 0 1000
FAM53A
0.021 0.57
0 0.2 0.4
-1000 0 1000
SYP
1.8e-05 0.48
0 0.15 0.3
-1000 0 1000
C14orf2
2.2 2.8
0 1 2
-1000 0 1000
NRN1L
0.00061 0.45
0 0.15 0.3
-1000 0 1000
TM9SF2
0.0039 0.36
0 0.1 0.2
-1000 0 1000
DYNLL2
0.15 0.97
0 0.25 0.5
-1000 0 1000
COX6A1
2.7 3.2
0 1.5 3
-1000 0 1000
ROBO2
5.6e-06 0.29
0 0.08 0.16
-1000 0 1000
ENSGALG00000010034
0.011 0.45
0 0.15 0.3
-1000 0 1000
ENSGALG00000046550
1.6e-06 0.44
0 0.15 0.3
-1000 0 1000
ENSGALG00000051159
0.02 0.54
0 0.15 0.3
-1000 0 1000
OPTC
2.5e-06 0.21
0 0.08 0.16
-1000 0 1000
LRP1
0.0023 0.57
0 0.1 0.2
-1000 0 1000
POMP
1.2 2.1
0 0.8 1.6
-1000 0 1000

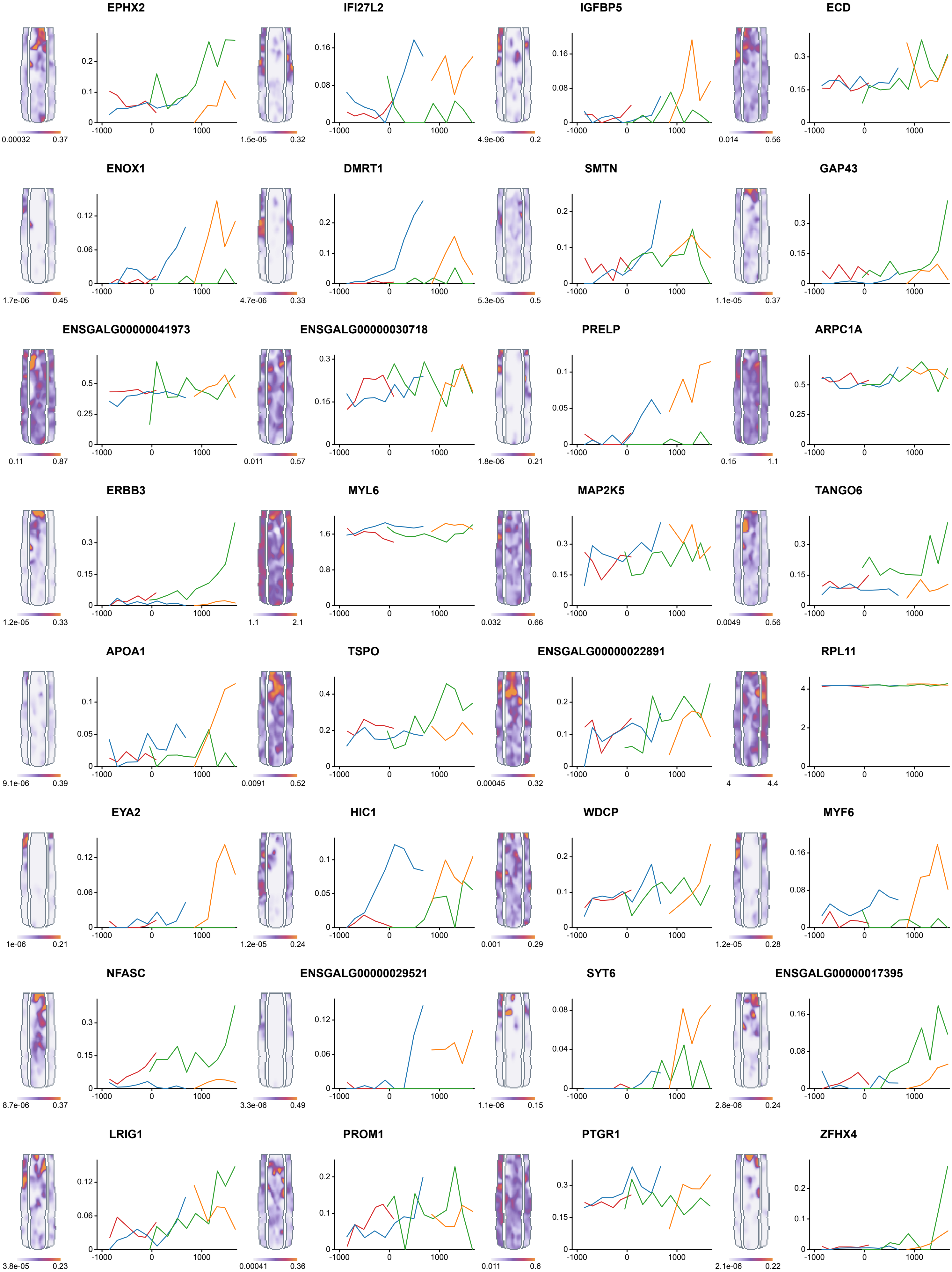

EPHX2
0.2
0.1
0
-1000 0 1000
0.00032 0.37
IFI27L2
0.16
0.08
0
-1000 0 1000
1.5e-05 0.32
IGFBP5
0.16
0.08
0
-1000 0 1000
4.9e-06 0.2
ECD
0.3
0.15
0
-1000 0 1000
0.014 0.56
ENOX1
0.12
0.06
0
-1000 0 1000
1.7e-06 0.45
DMRT1
0.2
0.1
0
-1000 0 1000
4.7e-06 0.33
SMTN
0.2
0.1
0
-1000 0 1000
5.3e-05 0.5
GAP43
0.3
0.15
0
-1000 0 1000
1.1e-05 0.37
ENSGALG00000041973
0.5
0.25
0
-1000 0 1000
0.11 0.87
ENSGALG00000030718
0.3
0.15
0
-1000 0 1000
0.011 0.57
PRELP
0.1
0.05
0
-1000 0 1000
1.8e-06 0.21
ARPC1A
0.5
0.25
0
-1000 0 1000
0.15 1.1
ERBB3
0.3
0.15
0
-1000 0 1000
1.2e-05 0.33
MYL6
1.6
0.8
0
-1000 0 1000
1.1 2.1
MAP2K5
0.3
0.15
0
-1000 0 1000
0.032 0.66
TANGO6
0.3
0.15
0
-1000 0 1000
0.0049 0.56
APOA1
0.1
0.05
0
-1000 0 1000
9.1e-06 0.39
TSPO
0.4
0.2
0
-1000 0 1000
0.0091 0.52
ENSGALG00000022891
0.2
0.1
0
-1000 0 1000
0.00045 0.32
RPL11
4
2
0
-1000 0 1000
4 4.4
EYA2
0.12
0.06
0
-1000 0 1000
1e-06 0.21
HIC1
0.1
0.05
0
-1000 0 1000
1.2e-05 0.24
WDCP
0.2
0.1
0
-1000 0 1000
0.001 0.29
MYF6
0.16
0.08
0
-1000 0 1000
1.2e-05 0.28
NFASC
0.3
0.15
0
-1000 0 1000
8.7e-06 0.37
ENSGALG00000029521
0.12
0.06
0
-1000 0 1000
3.3e-06 0.49
SYT6
0.08
0.04
0
-1000 0 1000
1.1e-06 0.15
ENSGALG00000017395
0.16
0.08
0
-1000 0 1000
2.8e-06 0.24
LRIG1
0.12
0.06
0
-1000 0 1000
3.8e-05 0.23
PROM1
0.2
0.1
0
-1000 0 1000
0.00041 0.36
PTGR1
0.3
0.15
0
-1000 0 1000
0.011 0.6
ZFHX4
0.2
0.1
0
-1000 0 1000
2.1e-06 0.22

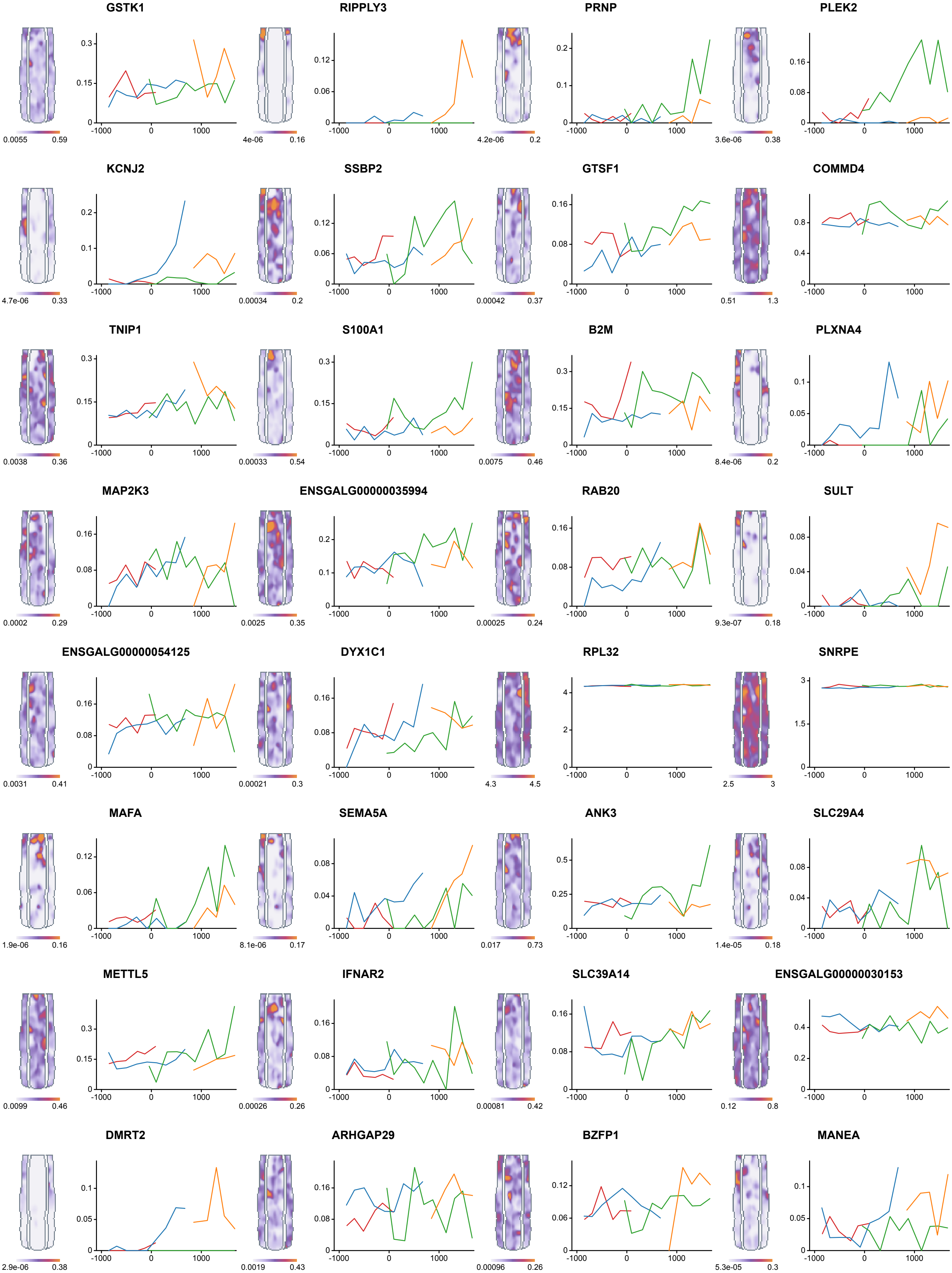

GSTK1
0.3
0.15
0
-1000 0 1000
0.0055 0.59
RIPPLY3
0.12
0.06
0
-1000 0 1000
4e-06 0.16
PRNP
0.2
0.1
0
-1000 0 1000
4.2e-06 0.2
PLEK2
0.16
0.08
0
-1000 0 1000
3.6e-06 0.38
KCNJ2
0.2
0.1
0
-1000 0 1000
4.7e-06 0.33
SSBP2
0.12
0.06
0
-1000 0 1000
0.00034 0.2
GTSF1
0.16
0.08
0
-1000 0 1000
0.00042 0.37
COMMD4
0.8
0.4
0
-1000 0 1000
0.51 1.3
TNIP1
0.3
0.15
0
-1000 0 1000
0.0038 0.36
S100A1
0.3
0.15
0
-1000 0 1000
0.00033 0.54
B2M
0.3
0.15
0
-1000 0 1000
0.0075 0.46
PLXNA4
0.1
0.05
0
-1000 0 1000
8.4e-06 0.2
MAP2K3
0.16
0.08
0
-1000 0 1000
0.0002 0.29
ENSGALG00000035994
0.2
0.1
0
-1000 0 1000
0.0025 0.35
RAB20
0.16
0.08
0
-1000 0 1000
0.00025 0.24
SULT
0.08
0.04
0
-1000 0 1000
9.3e-07 0.18
ENSGALG00000054125
0.16
0.08
0
-1000 0 1000
0.0031 0.41
DYX1C1
0.16
0.08
0
-1000 0 1000
0.00021 0.3
RPL32
4
2
0
-1000 0 1000
4.3 4.5
SNRPE
3
1.5
0
-1000 0 1000
2.5 3
MAFA
0.12
0.06
0
-1000 0 1000
1.9e-06 0.16
SEMA5A
0.08
0.04
0
-1000 0 1000
8.1e-06 0.17
ANK3
0.5
0.25
0
-1000 0 1000
0.017 0.73
SLC29A4
0.08
0.04
0
-1000 0 1000
1.4e-05 0.18
METTL5
0.3
0.15
0
-1000 0 1000
0.0099 0.46
IFNAR2
0.16
0.08
0
-1000 0 1000
0.00026 0.26
SLC39A14
0.16
0.08
0
-1000 0 1000
0.00081 0.42
ENSGALG00000030153
0.4
0.2
0
-1000 0 1000
0.12 0.8
DMRT2
0.1
0.05
0
-1000 0 1000
2.9e-06 0.38
ARHGAP29
0.16
0.08
0
-1000 0 1000
0.0019 0.43
BZFP1
0.12
0.06
0
-1000 0 1000
0.00096 0.26
MANEA
0.1
0.05
0
-1000 0 1000
5.3e-05 0.3

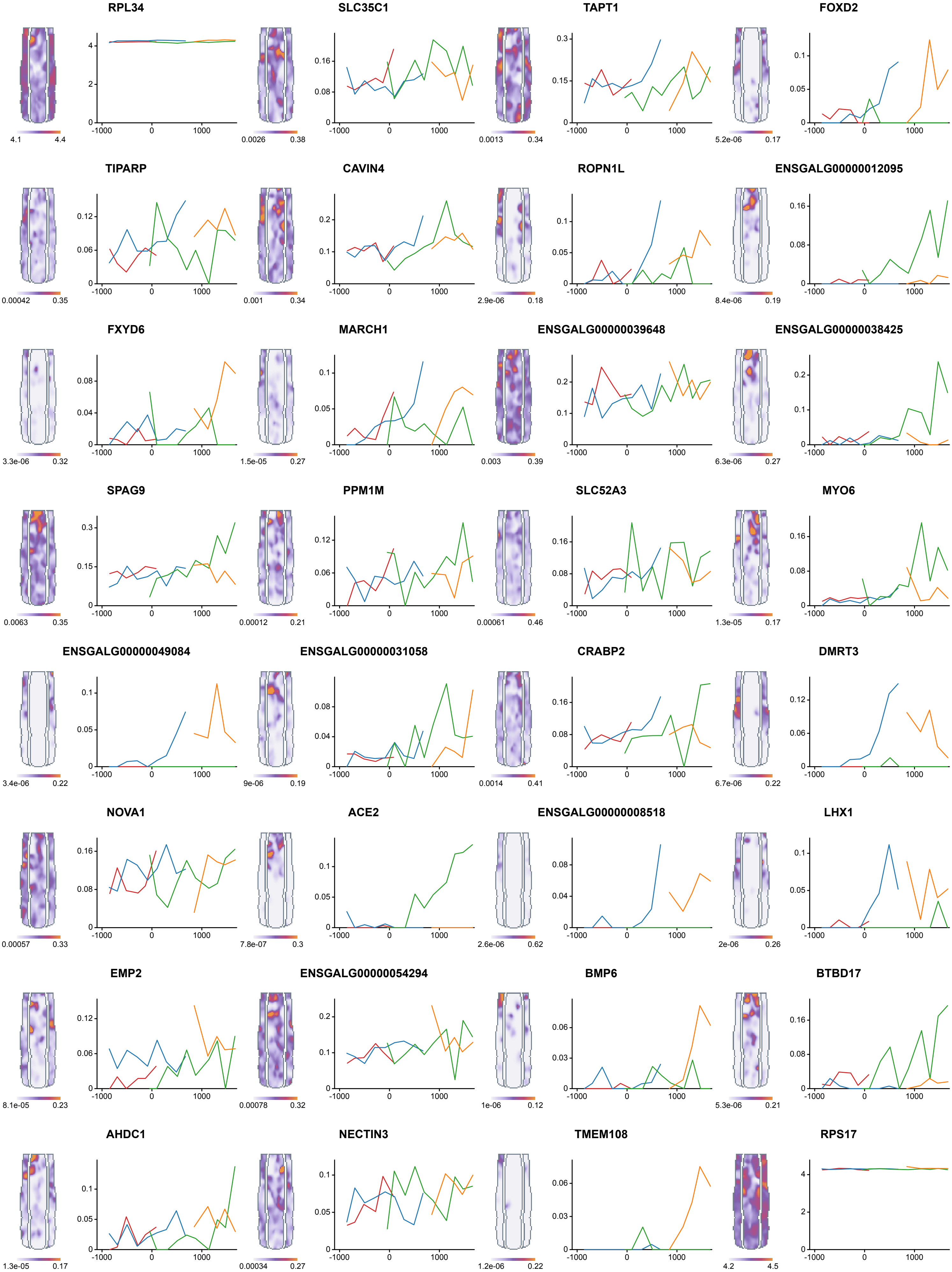

RPL34
4
2
0
-1000 0 1000
4.1 4.4
SLC35C1
0.16
0.08
0
-1000 0 1000
0.0026 0.38
TAPT1
0.3
0.15
0
-1000 0 1000
0.0013 0.34
FOXD2
0.1
0.05
0
-1000 0 1000
5.2e-06 0.17
TIPARP
0.12
0.06
0
-1000 0 1000
0.00042 0.35
CAVIN4
0.2
0.1
0
-1000 0 1000
0.001 0.34
ROPN1L
0.1
0.05
0
-1000 0 1000
2.9e-06 0.18
ENSGALG00000012095
0.16
0.08
0
-1000 0 1000
8.4e-06 0.19
FXYD6
0.08
0.04
0
-1000 0 1000
3.3e-06 0.32
MARCH1
0.1
0.05
0
-1000 0 1000
1.5e-05 0.27
ENSGALG00000039648
0.2
0.1
0
-1000 0 1000
0.003 0.39
ENSGALG00000038425
0.2
0.1
0
-1000 0 1000
6.3e-06 0.27
SPAG9
0.3
0.15
0
-1000 0 1000
0.0063 0.35
PPM1M
0.12
0.06
0
-1000 0 1000
0.00012 0.21
SLC52A3
0.16
0.08
0
-1000 0 1000
0.00061 0.46
MYO6
0.16
0.08
0
-1000 0 1000
1.3e-05 0.17
ENSGALG00000049084
0.1
0.05
0
-1000 0 1000
3.4e-06 0.22
ENSGALG00000031058
0.08
0.04
0
-1000 0 1000
9e-06 0.19
CRABP2
0.16
0.08
0
-1000 0 1000
0.0014 0.41
DMRT3
0.12
0.06
0
-1000 0 1000
6.7e-06 0.22
NOVA1
0.16
0.08
0
-1000 0 1000
0.00057 0.33
ACE2
0.1
0.05
0
-1000 0 1000
7.8e-07 0.3
ENSGALG00000008518
0.08
0.04
0
-1000 0 1000
2.6e-06 0.62
LHX1
0.1
0.05
0
-1000 0 1000
2e-06 0.26
EMP2
0.12
0.06
0
-1000 0 1000
8.1e-05 0.23
ENSGALG00000054294
0.2
0.1
0
-1000 0 1000
0.00078 0.32
BMP6
0.06
0.03
0
-1000 0 1000
1e-06 0.12
BTBD17
0.16
0.08
0
-1000 0 1000
5.3e-06 0.21
AHDC1
0.1
0.05
0
-1000 0 1000
1.3e-05 0.17
NECTIN3
0.1
0.05
0
-1000 0 1000
0.00034 0.27
TMEM108
0.06
0.03
0
-1000 0 1000
1.2e-06 0.22
RPS17
4
2
0
-1000 0 1000
4.2 4.5

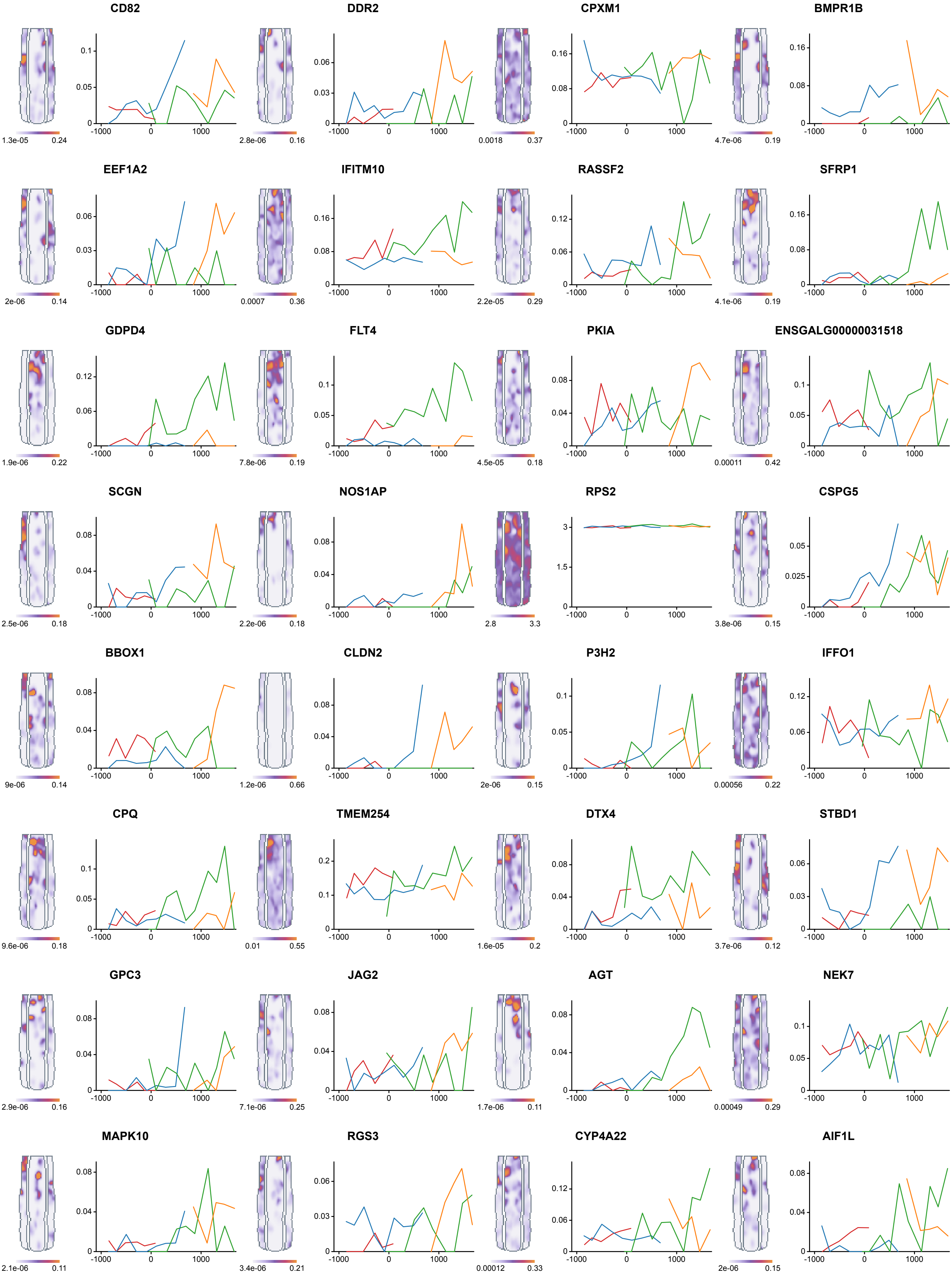

CD82
0.1
0.05
0
-1000 0 1000
1.3e-05 0.24
DDR2
0.06
0.03
0
-1000 0 1000
2.8e-06 0.16
CPXM1
0.16
0.08
0
-1000 0 1000
0.0018 0.37
BMPR1B
0.16
0.08
0
-1000 0 1000
4.7e-06 0.19
EEF1A2
0.06
0.03
0
-1000 0 1000
2e-06 0.14
IFITM10
0.16
0.08
0
-1000 0 1000
0.0007 0.36
RASSF2
0.12
0.06
0
-1000 0 1000
2.2e-05 0.29
SFRP1
0.16
0.08
0
-1000 0 1000
4.1e-06 0.19
GDPD4
0.12
0.06
0
-1000 0 1000
1.9e-06 0.22
FLT4
0.1
0.05
0
-1000 0 1000
7.8e-06 0.19
PKIA
0.08
0.04
0
-1000 0 1000
4.5e-05 0.18
ENSGALG00000031518
0.1
0.05
0
-1000 0 1000
0.00011 0.42
SCGN
0.08
0.04
0
-1000 0 1000
2.5e-06 0.18
NOS1AP
0.08
0.04
0
-1000 0 1000
2.2e-06 0.18
RPS2
3
1.5
0
-1000 0 1000
2.8 3.3
CSPG5
0.05
0.025
0
-1000 0 1000
3.8e-06 0.15
BBOX1
0.08
0.04
0
-1000 0 1000
9e-06 0.14
CLDN2
0.08
0.04
0
-1000 0 1000
1.2e-06 0.66
P3H2
0.1
0.05
0
-1000 0 1000
2e-06 0.15
IFFO1
0.12
0.06
0
-1000 0 1000
0.00056 0.22
CPQ
0.1
0.05
0
-1000 0 1000
9.6e-06 0.18
TMEM254
0.2
0.1
0
-1000 0 1000
0.01 0.55
DTX4
0.08
0.04
0
-1000 0 1000
1.6e-05 0.2
STBD1
0.06
0.03
0
-1000 0 1000
3.7e-06 0.12
GPC3
0.08
0.04
0
-1000 0 1000
2.9e-06 0.16
JAG2
0.08
0.04
0
-1000 0 1000
7.1e-06 0.25
AGT
0.08
0.04
0
-1000 0 1000
1.7e-06 0.11
NEK7
0.1
0.05
0
-1000 0 1000
0.00049 0.29
MAPK10
0.08
0.04
0
-1000 0 1000
2.1e-06 0.11
RGS3
0.06
0.03
0
-1000 0 1000
3.4e-06 0.21
CYP4A22
0.12
0.06
0
-1000 0 1000
0.00012 0.33
AIF1L
0.08
0.04
0
-1000 0 1000
2e-06 0.15

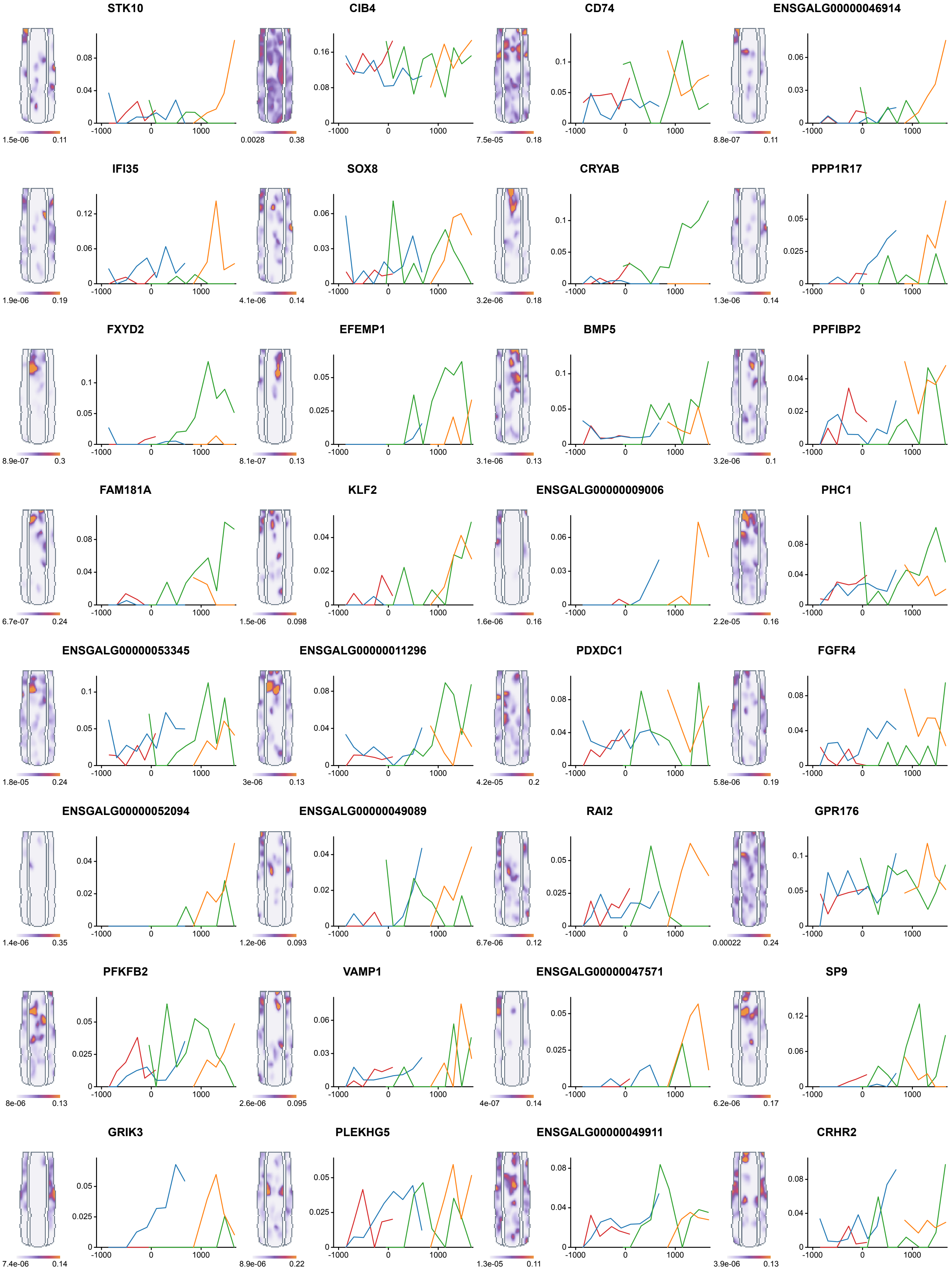

STK10
0.08 0.04 0
-1000 0 1000
1.5e-06 0.11
CIB4
0.16 0.08 0
-1000 0 1000
0.0028 0.38
CD74
0.1 0.05 0
-1000 0 1000
7.5e-05 0.18
ENSGALG00000046914
0.06 0.03 0
-1000 0 1000
8.8e-07 0.11
IFI35
0.12 0.06 0
-1000 0 1000
1.9e-06 0.19
SOX8
0.06 0.03 0
-1000 0 1000
4.1e-06 0.14
CRYAB
0.1 0.05 0
-1000 0 1000
3.2e-06 0.18
PPP1R17
0.05 0.025 0
-1000 0 1000
1.3e-06 0.14
FXYD2
0.1 0.05 0
-1000 0 1000
8.9e-07 0.3
EFEMP1
0.05 0.025 0
-1000 0 1000
8.1e-07 0.13
BMP5
0.1 0.05 0
-1000 0 1000
3.1e-06 0.13
PPFIBP2
0.04 0.02 0
-1000 0 1000
3.2e-06 0.1
FAM181A
0.08 0.04 0
-1000 0 1000
6.7e-07 0.24
KLF2
0.04 0.02 0
-1000 0 1000
1.5e-06 0.098
ENSGALG00000009006
0.06 0.03 0
-1000 0 1000
1.6e-06 0.16
PHC1
0.08 0.04 0
-1000 0 1000
2.2e-05 0.16
ENSGALG00000053345
0.1 0.05 0
-1000 0 1000
1.8e-05 0.24
ENSGALG00000011296
0.08 0.04 0
-1000 0 1000
3e-06 0.13
PDXDC1
0.08 0.04 0
-1000 0 1000
4.2e-05 0.2
FGFR4
0.08 0.04 0
-1000 0 1000
5.8e-06 0.19
ENSGALG00000052094
0.04 0.02 0
-1000 0 1000
1.4e-06 0.35
ENSGALG00000049089
0.04 0.02 0
-1000 0 1000
1.2e-06 0.093
RAI2
0.05 0.025 0
-1000 0 1000
6.7e-06 0.12
GPR176
0.1 0.05 0
-1000 0 1000
0.00022 0.24
PFKFB2
0.05 0.025 0
-1000 0 1000
8e-06 0.13
VAMP1
0.06 0.03 0
-1000 0 1000
2.6e-06 0.095
ENSGALG00000047571
0.05 0.025 0
-1000 0 1000
4e-07 0.14
SP9
0.12 0.06 0
-1000 0 1000
6.2e-06 0.17
GRIK3
0.05 0.025 0
-1000 0 1000
7.4e-06 0.14
PLEKHG5
0.05 0.025 0
-1000 0 1000
8.9e-06 0.22
ENSGALG00000049911
0.08 0.04 0
-1000 0 1000
1.3e-05 0.11
CRHR2
0.08 0.04 0
-1000 0 1000
3.9e-06 0.13

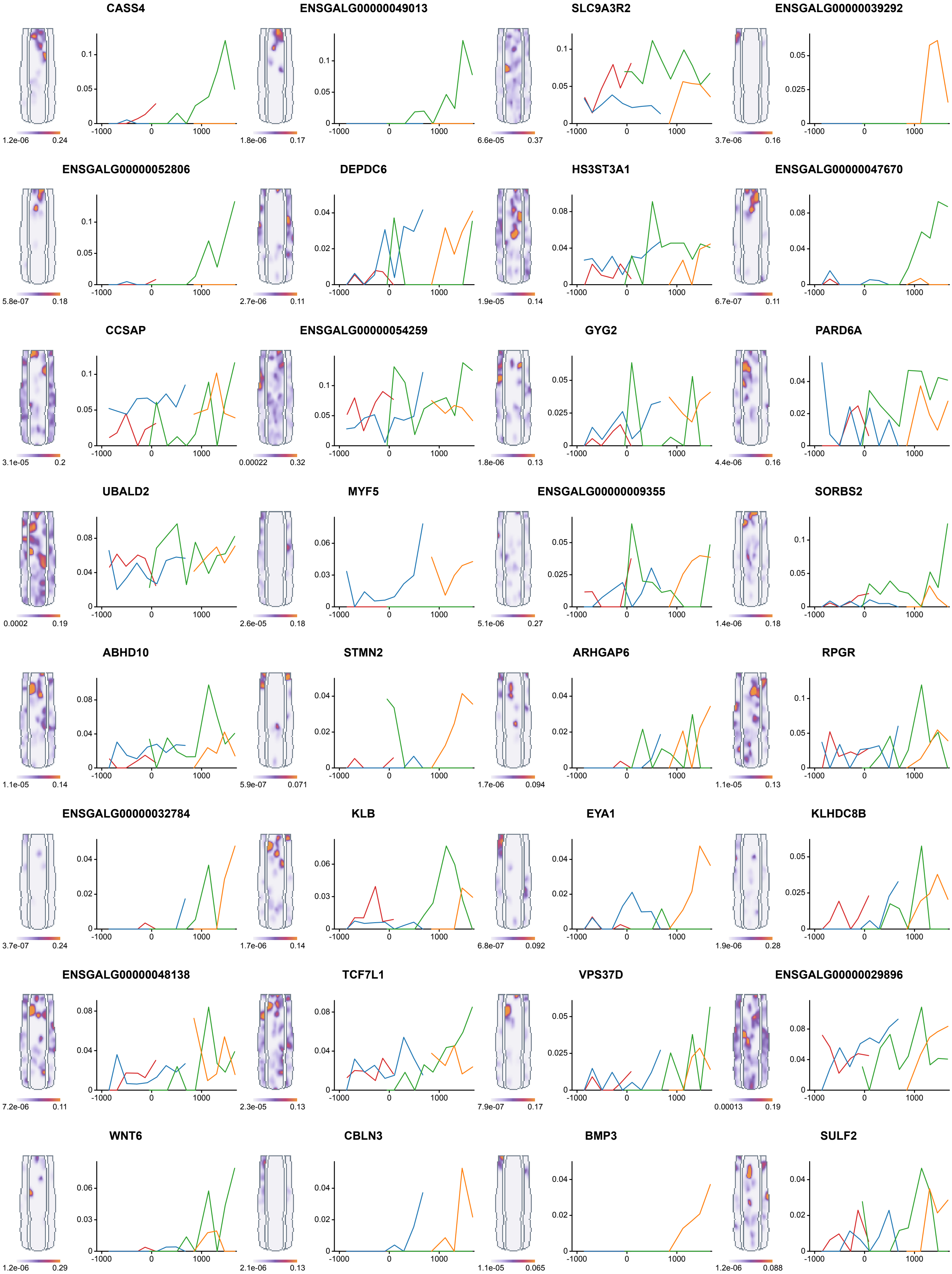

CASS4
0.1
0.05
0
-1000 0 1000
1.2e-06 0.24
ENSGALG00000049013
0.1
0.05
0
-1000 0 1000
1.8e-06 0.17
SLC9A3R2
0.1
0.05
0
-1000 0 1000
6.6e-05 0.37
ENSGALG00000039292
0.05
0.025
0
-1000 0 1000
3.7e-06 0.16
ENSGALG00000052806
0.1
0.05
0
-1000 0 1000
5.8e-07 0.18
DEPDC6
0.04
0.02
0
-1000 0 1000
2.7e-06 0.11
HS3ST3A1
0.08
0.04
0
-1000 0 1000
1.9e-05 0.14
ENSGALG00000047670
0.08
0.04
0
-1000 0 1000
6.7e-07 0.11
CCSAP
0.1
0.05
0
-1000 0 1000
3.1e-05 0.2
ENSGALG00000054259
0.1
0.05
0
-1000 0 1000
0.00022 0.32
GYG2
0.05
0.025
0
-1000 0 1000
1.8e-06 0.13
PARD6A
0.04
0.02
0
-1000 0 1000
4.4e-06 0.16
UBALD2
0.08
0.04
0
-1000 0 1000
0.0002 0.19
MYF5
0.06
0.03
0
-1000 0 1000
2.6e-05 0.18
ENSGALG00000009355
0.05
0.025
0
-1000 0 1000
5.1e-06 0.27
SORBS2
0.1
0.05
0
-1000 0 1000
1.4e-06 0.18
ABHD10
0.08
0.04
0
-1000 0 1000
1.1e-05 0.14
STMN2
0.04
0.02
0
-1000 0 1000
5.9e-07 0.071
ARHGAP6
0.04
0.02
0
-1000 0 1000
1.7e-06 0.094
RPGR
0.1
0.05
0
-1000 0 1000
1.1e-05 0.13
ENSGALG00000032784
0.04
0.02
0
-1000 0 1000
3.7e-07 0.24
KLB
0.06
0.03
0
-1000 0 1000
1.7e-06 0.14
EYA1
0.04
0.02
0
-1000 0 1000
6.8e-07 0.092
KLHDC8B
0.05
0.025
0
-1000 0 1000
1.9e-06 0.28
ENSGALG00000048138
0.08
0.04
0
-1000 0 1000
7.2e-06 0.11
TCF7L1
0.08
0.04
0
-1000 0 1000
2.3e-05 0.13
VPS37D
0.05
0.025
0
-1000 0 1000
7.9e-07 0.17
ENSGALG00000029896
0.08
0.04
0
-1000 0 1000
0.00013 0.19
WNT6
0.06
0.03
0
-1000 0 1000
1.2e-06 0.29
CBLN3
0.04
0.02
0
-1000 0 1000
2.1e-06 0.13
BMP3
0.04
0.02
0
-1000 0 1000
1.1e-05 0.065
SULF2
0.04
0.02
0
-1000 0 1000
1.2e-06 0.088

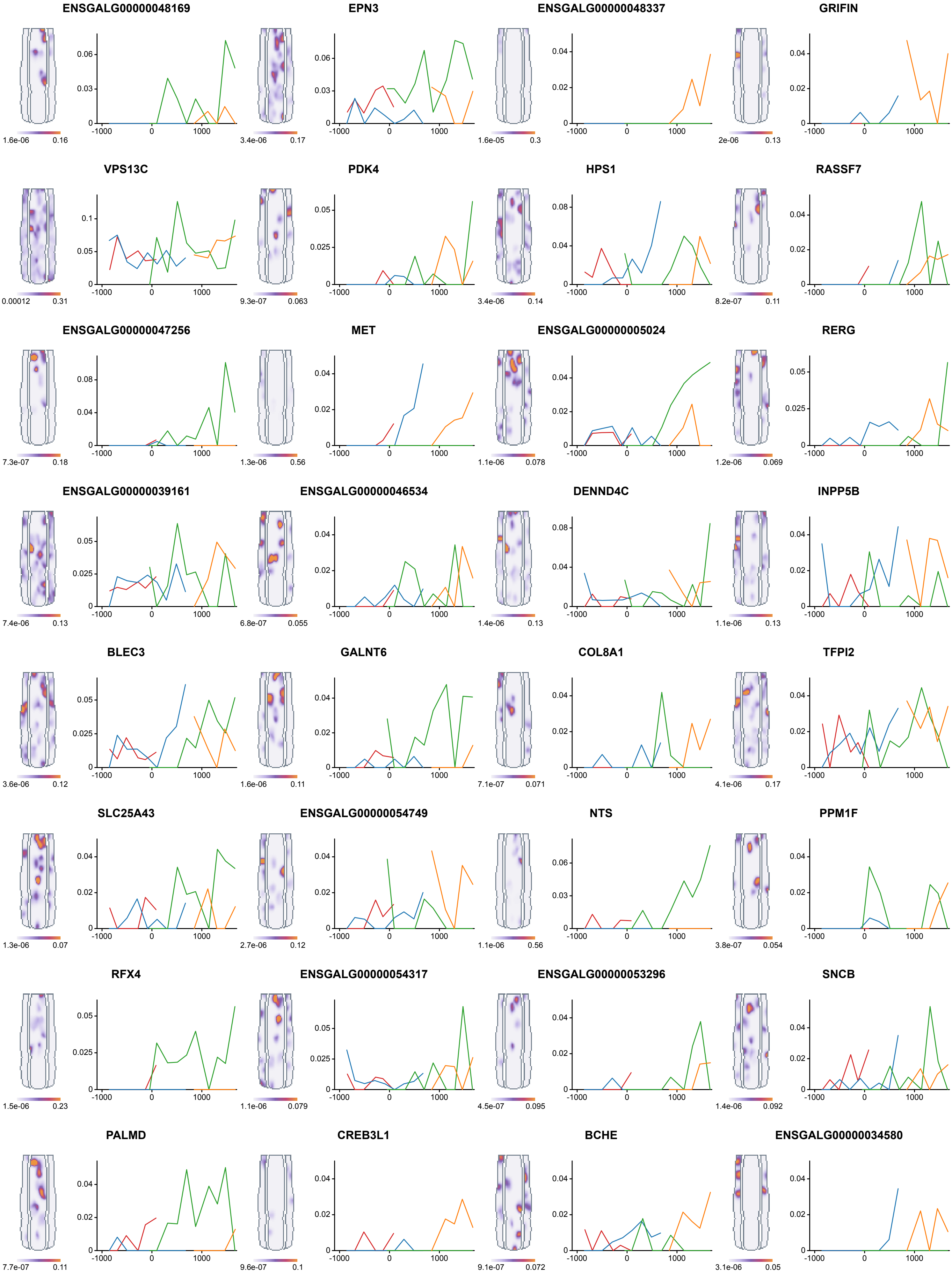

ENSGALG00000048169
0.06
0.03
0
-1000 0 1000
1.6e-06 0.16
EPN3
0.06
0.03
0
-1000 0 1000
3.4e-06 0.17
ENSGALG00000048337
0.04
0.02
0
-1000 0 1000
1.6e-05 0.3
GRIFIN
0.04
0.02
0
-1000 0 1000
2e-06 0.13
VPS13C
0.1
0.05
0
-1000 0 1000
0.00012 0.31
PDK4
0.05
0.025
0
-1000 0 1000
9.3e-07 0.063
HPS1
0.08
0.04
0
-1000 0 1000
3.4e-06 0.14
RASSF7
0.04
0.02
0
-1000 0 1000
8.2e-07 0.11
ENSGALG00000047256
0.08
0.04
0
-1000 0 1000
7.3e-07 0.18
MET
0.04
0.02
0
-1000 0 1000
1.3e-06 0.56
ENSGALG00000005024
0.04
0.02
0
-1000 0 1000
1.1e-06 0.078
RERG
0.05
0.025
0
-1000 0 1000
1.2e-06 0.069
ENSGALG00000039161
0.05
0.025
0
-1000 0 1000
7.4e-06 0.13
ENSGALG00000046534
0.04
0.02
0
-1000 0 1000
6.8e-07 0.055
DENND4C
0.08
0.04
0
-1000 0 1000
1.4e-06 0.13
INPP5B
0.04
0.02
0
-1000 0 1000
1.1e-06 0.13
BLEC3
0.05
0.025
0
-1000 0 1000
3.6e-06 0.12
GALNT6
0.04
0.02
0
-1000 0 1000
1.6e-06 0.11
COL8A1
0.04
0.02
0
-1000 0 1000
7.1e-07 0.071
TFPI2
0.04
0.02
0
-1000 0 1000
4.1e-06 0.17
SLC25A43
0.04
0.02
0
-1000 0 1000
1.3e-06 0.07
ENSGALG00000054749
0.04
0.02
0
-1000 0 1000
2.7e-06 0.12
NTS
0.06
0.03
0
-1000 0 1000
1.1e-06 0.56
PPM1F
0.04
0.02
0
-1000 0 1000
3.8e-07 0.054
RFX4
0.05
0.025
0
-1000 0 1000
1.5e-06 0.23
ENSGALG00000054317
0.05
0.025
0
-1000 0 1000
1.1e-06 0.079
ENSGALG00000053296
0.04
0.02
0
-1000 0 1000
4.5e-07 0.095
SNCB
0.04
0.02
0
-1000 0 1000
1.4e-06 0.092
PALMD
0.04
0.02
0
-1000 0 1000
7.7e-07 0.11
CREB3L1
0.04
0.02
0
-1000 0 1000
9.6e-07 0.1
BCHE
0.04
0.02
0
-1000 0 1000
9.1e-07 0.072
ENSGALG00000034580
0.04
0.02
0
-1000 0 1000
3.1e-06 0.05

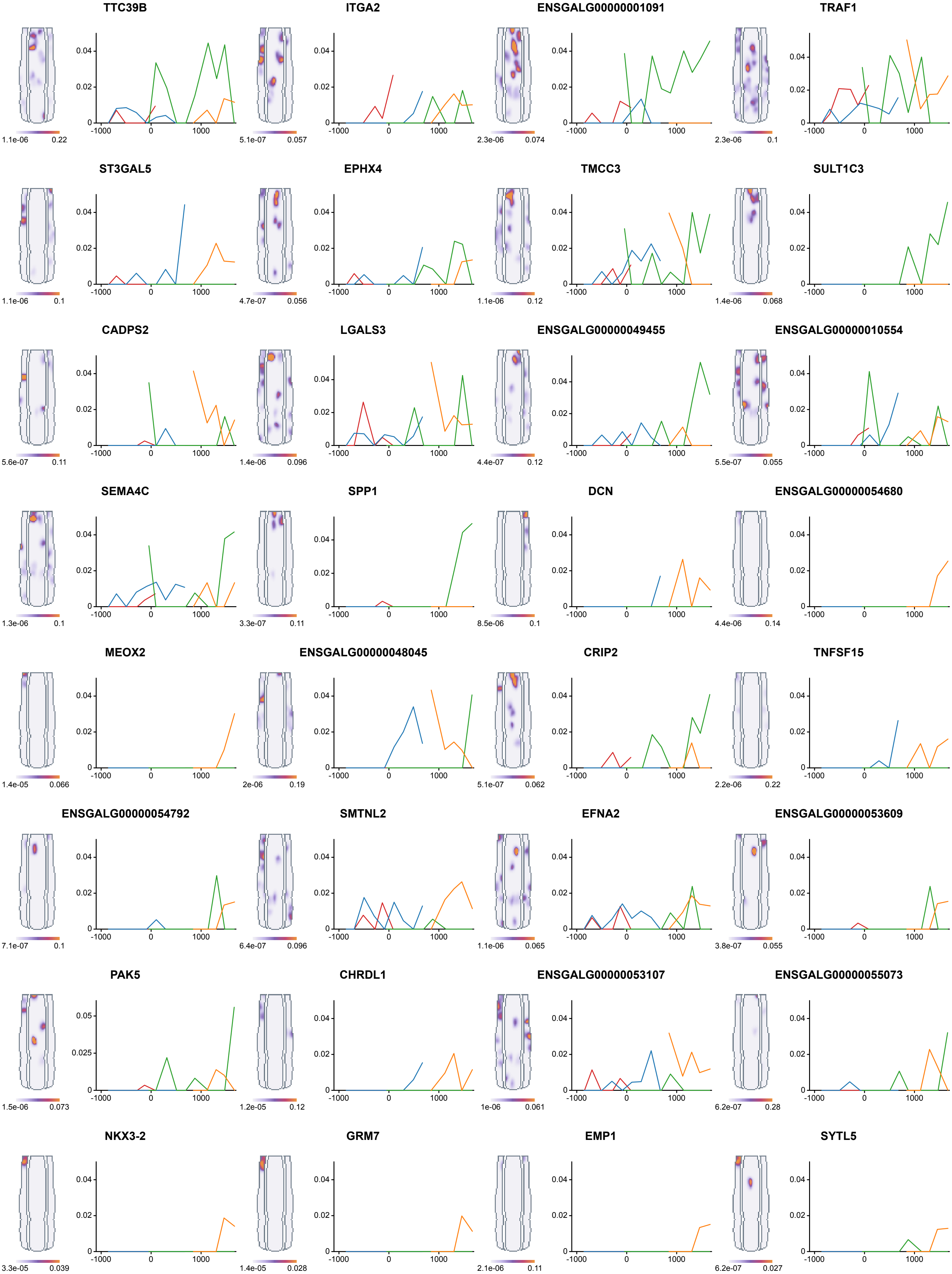

TTC39B
0.04
0.02
0
-1000 0 1000
1.1e-06 0.22
ITGA2
0.04
0.02
0
-1000 0 1000
5.1e-07 0.057
ENSGALG00000001091
0.04
0.02
0
-1000 0 1000
2.3e-06 0.074
TRAF1
0.04
0.02
0
-1000 0 1000
2.3e-06 0.1
ST3GAL5
0.04
0.02
0
-1000 0 1000
1.1e-06 0.1
EPHX4
0.04
0.02
0
-1000 0 1000
4.7e-07 0.056
TMCC3
0.04
0.02
0
-1000 0 1000
1.1e-06 0.12
SULT1C3
0.04
0.02
0
-1000 0 1000
1.4e-06 0.068
CADPS2
0.04
0.02
0
-1000 0 1000
5.6e-07 0.11
LGALS3
0.04
0.02
0
-1000 0 1000
1.4e-06 0.096
ENSGALG00000049455
0.04
0.02
0
-1000 0 1000
4.4e-07 0.12
ENSGALG00000010554
0.04
0.02
0
-1000 0 1000
5.5e-07 0.055
SEMA4C
0.04
0.02
0
-1000 0 1000
1.3e-06 0.1
SPP1
0.04
0.02
0
-1000 0 1000
3.3e-07 0.11
DCN
0.04
0.02
0
-1000 0 1000
8.5e-06 0.1
ENSGALG00000054680
0.04
0.02
0
-1000 0 1000
4.4e-06 0.14
MEOX2
0.04
0.02
0
-1000 0 1000
1.4e-05 0.066
ENSGALG00000048045
0.04
0.02
0
-1000 0 1000
2e-06 0.19
CRIP2
0.04
0.02
0
-1000 0 1000
5.1e-07 0.062
TNFSF15
0.04
0.02
0
-1000 0 1000
2.2e-06 0.22
ENSGALG00000054792
0.04
0.02
0
-1000 0 1000
7.1e-07 0.1
SMTNL2
0.04
0.02
0
-1000 0 1000
6.4e-07 0.096
EFNA2
0.04
0.02
0
-1000 0 1000
1.1e-06 0.065
ENSGALG00000053609
0.04
0.02
0
-1000 0 1000
3.8e-07 0.055
PAK5
0.05
0.025
0
-1000 0 1000
1.5e-06 0.073
CHRDL1
0.04
0.02
0
-1000 0 1000
1.2e-05 0.12
ENSGALG00000053107
0.04
0.02
0
-1000 0 1000
1e-06 0.061
ENSGALG00000055073
0.04
0.02
0
-1000 0 1000
6.2e-07 0.28
NKX3-2
0.04
0.02
0
-1000 0 1000
3.3e-05 0.039
GRM7
0.04
0.02
0
-1000 0 1000
1.4e-05 0.028
EMP1
0.04
0.02
0
-1000 0 1000
2.1e-06 0.11
SYTL5
0.04
0.02
0
-1000 0 1000
6.2e-07 0.027

**IMPG1**

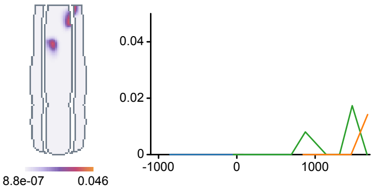


**DOK6**

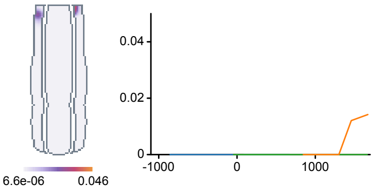


**BPIFB2**

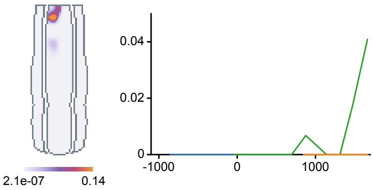


**AATK**

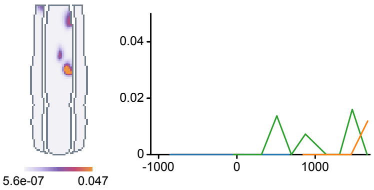


**ENSGALG00000050061**

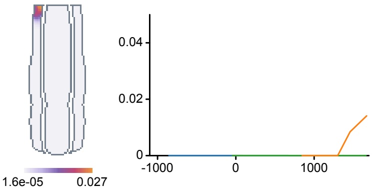


**ENSGALG00000048632**

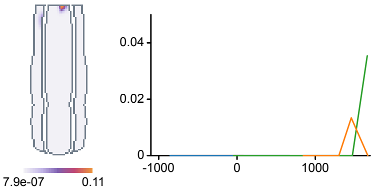
